# Understanding chemotaxis through AI-guided equation discovery from quantitative experimental data

**DOI:** 10.64898/2026.11.27.769733

**Authors:** David M. Versluis, Robert H. Insall

## Abstract

Chemotactic cells can read attractant gradients of varying steepness against background concentrations that vary by several orders of magnitude, but we lack a quantitative model that accurately predicts chemotactic efficiency across this range of conditions from local attractant concentration and gradient steepness. Here we use AI-supported symbolic regression to generate predictive equations for the chemotactic efficiency of *Dictyostelium* cells across a wide range of attractant gradients, taken from the ChemoTrack dataset. A large language model (LLM) generates equations that are iteratively refined to optimize their predictive accuracy and mathematical simplicity, and thus biological explainability. We compare this with PySR, a non-LLM symbolic regression approach, applied to the same data. Both approaches give equations that describe the chemotactic efficiency remarkably effectively, explaining 89-90% of its mean variation in held-back data. Despite their similar predictive power, only the LLM-generated equations can readily be interpreted in terms of biological mechanisms, and the two approaches make structurally different, experimentally testable predictions outside the measured range of conditions. The LLM typically generates equations combining three separable components: (i) activation requiring a significant background attractant concentration, (ii) strong inhibition by high background concentrations of attractant, and (iii) the ratio of gradient steepness to background concentration, with higher gradient steepness leading to more efficient chemotaxis. These three features appear in 27 of 30 independent searches; strikingly, the characteristic concentrations for activation and inhibition differ by several orders of magnitude, and neither corresponds to the receptor’s Kd. The final component echoes Weber’s law, which is commonly used to model perception. Remarkably, the accuracy and plausibility of the equations are improved by providing the LLM with even minimal biological context. Optimizing the complexity penalty can give simpler equations that retain their biological explainability and essentially all their predictive power. In conclusion, we find that AI-guided symbolic regression can exploit existing biological knowledge to discover mathematical laws directly from quantitative data, that can be explained and experimentally tested even in complex processes like chemotaxis.

## 1 Introduction

Chemotaxis, the directed migration of cells along gradients of attractant, steers cells in processes ranging from embryonic development to immune responses and cancer invasion. Chemotactic cells are remarkably versatile: *Dictyostelium* cells, for example, can follow gradients of widely varying steepness against background concentrations that range over several orders of magnitude [1]. It remains unclear, however, exactly how the efficiency of eukaryotic chemotaxis depends on the local concentration and gradient of attractant. Earlier experiments have produced explanations and equations for parts of this dependence [2, 3, 4]. These studies were based on relatively small datasets, and typically used cAMP, an attractant that cells both break down and secrete themselves. Both processes reshape the gradient that cells experience [5, 6, 1], so that the true local concentration and gradient experienced by each cell are unknown.

We have now created large datasets that allow direct inference of equations and parameters [1]. The ChemoTrack dataset is based on *Dictyostelium* cells that cannot secrete cAMP [7], migrating in linear gradients of Sp-cAMPS, a cAMP analogue that cannot be broken down by the cells [8]. Cells were imaged in direct-view chambers [9] under 32 linear gradients and 8 uniform-concentration controls, giving around 60,000 images (Fig. 1A) that, when tracked, have around half a million cell tracks, each at a precisely known concentration and gradient (Fig. 1B&C). We have used this dataset to infer equations and their parameters directly from the data, rather than testing a small number of hypotheses formulated beforehand.

To generate equations we use symbolic regression (SR). SR finds equations that describe data by searching through the space of mathematical expressions [10]. Classical symbolic regression, here represented by PySR [11], uses techniques from evolutionary algorithms to mutate and recombine expression trees that represent equations. This can produce accurate equations, but the forms it finds are often hard to read, and harder to map onto biological mechanisms, as they are selected only for their fit and simplicity, not for their meaning. Recently, approaches such as FunSearch and LLM-SR have been developed that use AI, specifically large language models (LLMs), to guide symbolic regression [12, 13]. In these approaches the LLM proposes new equations as short programs based on earlier programs, instead of the mutation and recombination that would take place in traditional SR. Such an approach has recently been used to find explainable tuning laws in neuroscience [14].

Here, we ask whether an LLM can propose equations for chemotaxis that are both predictive and biologically explainable. We use LLM-guided symbolic regression, with PySR as a control, to find equations that predict the chemotactic efficiency and speed of cells in ChemoTrack from their local concentration and gradient. We find that both the LLM-guided symbolic regression and PySR approaches predict chemotactic efficiency and speed similarly well, but that only the LLM produces equations that consist of interpretable parts. These equations make concrete predictions for conditions not covered by the data, which differ from those of PySR.

## 2 Results

### 2.1 Approach

We first re-tracked the 2×2 pixel-binned images of the ChemoTrack dataset [1] using Cellpose and Ultrack [15, 16, 17]. These AI-driven packages markedly increased the accuracy of cell tracking. We divided each individual cell’s track into 2-minute (5-frame) segments, and for each segment we calculated the chemotactic efficiency index (CEI), the displacement along the gradient divided by the path length [18], and the speed. We then grouped the segments of each condition in 100 µm bins along the gradient. Because the chambers give a linear gradient, this yielded a total of 400 bins, each with one concentration *C* and one gradient *G*. For each bin we calculated the mean CEI (Fig. 1B) and the mean speed (Fig. 1C).

We describe the generation process in full in the methods. Briefly, we split the ChemoTrack bins into three sets. 50% of the bins were used as a training set, 25% as a validation set, and a final 25% were held back for scoring the final equation (Fig. 1D). We then iteratively searched for one equation in *C* and *G* for each measure. In each iteration the equation proposer, either the LLM or the genetic algorithms of PySR, generates new equations. The constants of the proposed equations are then fitted on the training set, and the equations are scored on the validation set using a combination of fit quality and a complexity penalty scaled to the number of nodes and constants in the equation. The best-scoring equations are more likely to be given back to the proposer to be used in the next iteration. After a fixed number of iterations (30 for the LLM-based system, 100 for PySR) the best-scoring equation on the validation set is scored once on the held-back set, which is never used during the search. We report this held-back score as the share of the explainable variation between bins captured by the equation. For the LLM we use a publicly available open-weight model run locally (Qwen3.8-27B [19]), to ensure reproducibility. The software used is available at https://github.com/DMvers/Chemo-Eq.

**Figure 1:**
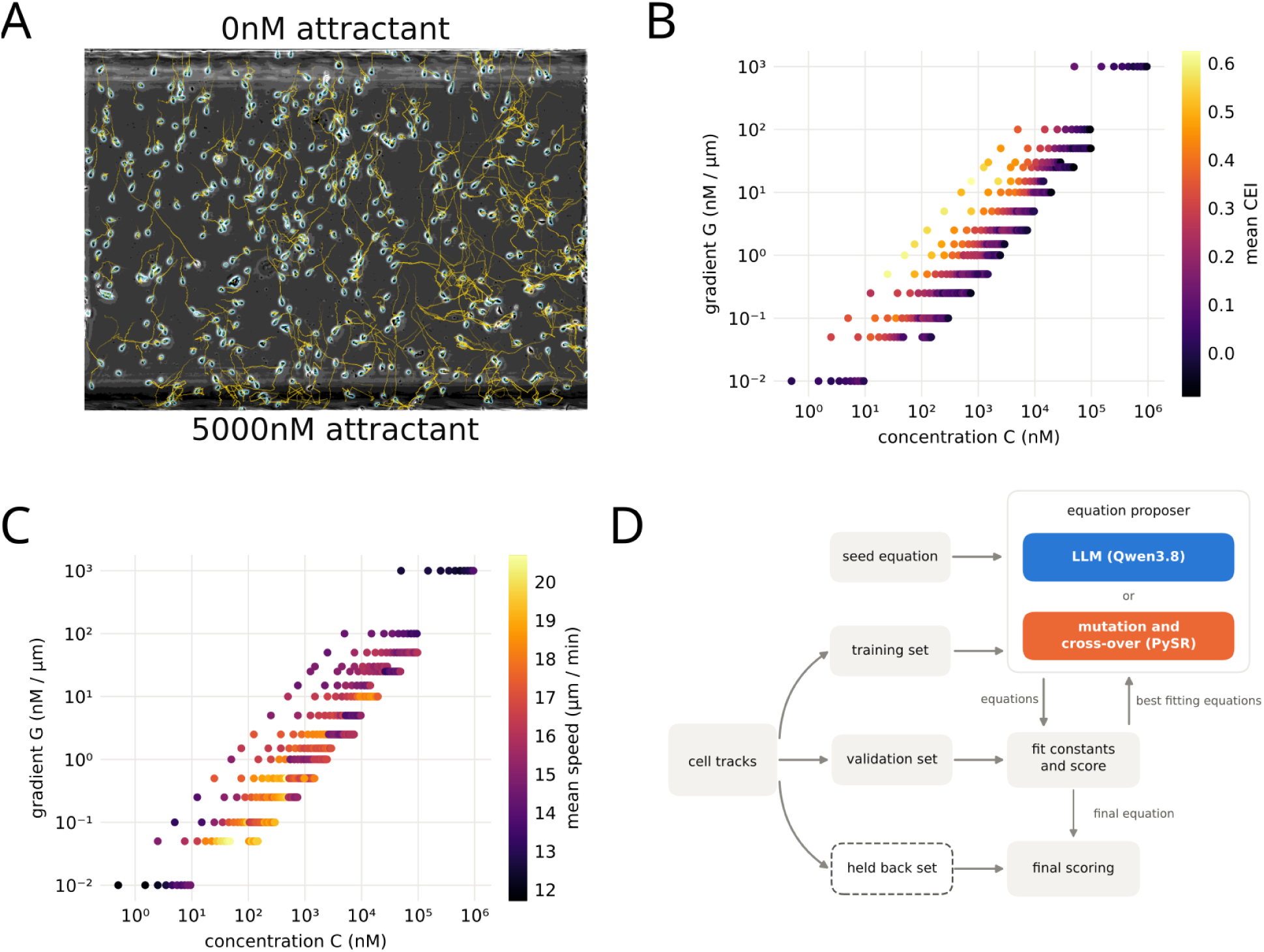
Observations and equation generation pipeline. A. Sample image of *Dictyostelium* cells in a steep gradient (0 to 5000 nM Sp-cAMPS across the 1 mm bridge) from ChemoTrack [1] and the tracks (yellow) we generated. B. Observed mean CEI per bin, by concentration and gradient, for the 32 gradient conditions of ChemoTrack [1] from our own tracks. C. As B, but for mean speed. D. Schematic of the equation generation approach. Equations are proposed either by an LLM or by PySR, fitted on the training set, and scored on the validation set; the best equations are fed back to the proposer. The final equation is scored once on the held-back set.

### 2.2 CEI can be predicted by the LLM or PySR, but only the LLM produces explainable equations

We started by generating equations for CEI, our measure of chemotactic efficiency. To make sure our results do not depend on the specific ChemoTrack bins used for training, we used 30 different splits between training, validation, and held-back sets. LLM searches typically settled within about 10 iterations, but we let them run for 30 iterations to make sure searches had stabilised (Fig. 2A). All 30 splits ended at a similar, excellent fit on the held-back data, with the median equation capturing 89% of the explainable variation on its held-back data. The equations predict CEI well, but not perfectly (*r* = 0.94 between predicted and observed CEI over all 30 equations and all 400 bins, Fig. 2B).

PySR, given the same data splits, required more iterations but converged to good equations well before the end of its run (Fig. 2C), and these equations had a very similar overall fit (median 0.89, *r* = 0.94, Fig. 2D). By fit alone, the two approaches are therefore equally good. The equations themselves, however, differ strongly. The LLM equations consist of discrete parts, each with a distinct function in building up the shape of the final predictions (Fig. 2E and S1 Table). PySR’s equations are typically a single ratio of polynomials that mixes concentration and gradient, with no separate parts to interpret (Fig. 2F and S2 Table). Across the 30 splits, the LLM typically proposed an equation that is the product of three parts: an increase in CEI with a higher ratio of gradient to concentration, *G/C*, a rise in CEI at low concentrations, and a decrease in CEI at high concentrations (Fig. 2E). For example, in the equation for split 0

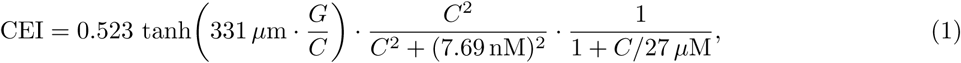

with *C* in nM and *G* in nM/µm (also shown in Fig. 2E). The first part is half-saturated when the gradient across a 10 µm cell is roughly 1.7% of the background concentration. The second part rises from zero to one for a background concentration between roughly 1 and 50 nM, and the third falls from one to zero between a background concentration of roughly 3 and 300 µM. All 30 LLM equations contain *G/C* or a simple variation such as *G/*(*C* + *X*), and 27 of the 30 contain both a rising and a falling term in *C* (S1 Table and S1 Fig.).

As these equations are explicit functions of *C* and *G*, they also predict CEI for combinations of concentration and gradient that are not in the dataset. The LLM equations predict high CEI in very steep gradients at intermediate background concentrations, and low CEI in steep gradients at very low concentrations (Fig. 2E, lower right, and S1 Fig). Interestingly, PySR typically predicts exactly the opposite for these two regions: low CEI in very steep gradients, and high CEI at steep gradients with very low concentrations (Fig. 2F and Fig. S2). We cannot distinguish between these two regimes with the current data, but the predictions could be tested experimentally.

The patterns we observe also hold when cos *θ*, the cosine of the angle between the direction of movement and the gradient, is used as a metric for chemotaxis instead of CEI. A search for equations for cos *θ* leads to very similar outcomes for both approaches, with median fits on held-back data of 0.90 for the LLM and 0.89 for PySR, and similar predictions as those produced by the same methods for CEI (Figs. S3-S5).

### 2.3 Speed is harder to predict and only interpretable when predicted by the LLM

We next had the LLM and PySR search for speed instead of CEI. The searches plateaued at a poorer and more variable fit for both the LLM and PySR equations, with median fits on held-back data of 0.61 and 0.58 (Fig. 3A and 3C). PySR searches in particular ended at widely different fits for different splits (Fig. 3C). The final equations also fit speed less well overall (*r* = 0.77 for LLM and 0.75 for PySR between predicted and observed speed, Fig. 3B and 3D). The LLM speed equations again consist of separate parts, typically a rise in speed at low concentrations, a decrease at high concentrations, and a small decrease with very steep gradients (Fig. 3E, Fig. S6 and S3 Table). For split 0, for example,

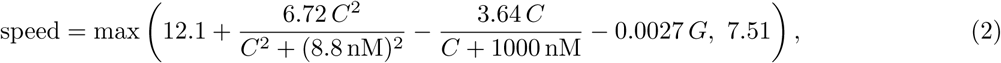

with speed in µm/min, *C* in nM and *G* in nM/µm. Interestingly, the rise in speed occurs at similar concentrations as the rise in CEI (half-maximal at 8.8 nM, against 7.69 nM for CEI in Fig. 2E). The PySR equations are now not only harder to interpret, but also contain very sharp transitions, as they frequently use terms such as tanh(*C* − 0.0044 *G*^3^ − 16.5) that switch from −1 to 1 within a few nanomolar, giving predictions with abrupt boundaries (Fig. 3F, S4 Table, and Fig. S7). We concluded that speed is much harder to predict than CEI from concentration and gradient alone. Much of the variation in speed between bins may stem from other sources, such as day-to-day differences between experiments. We therefore focus on CEI for the remainder of this work.

**Figure 2:**
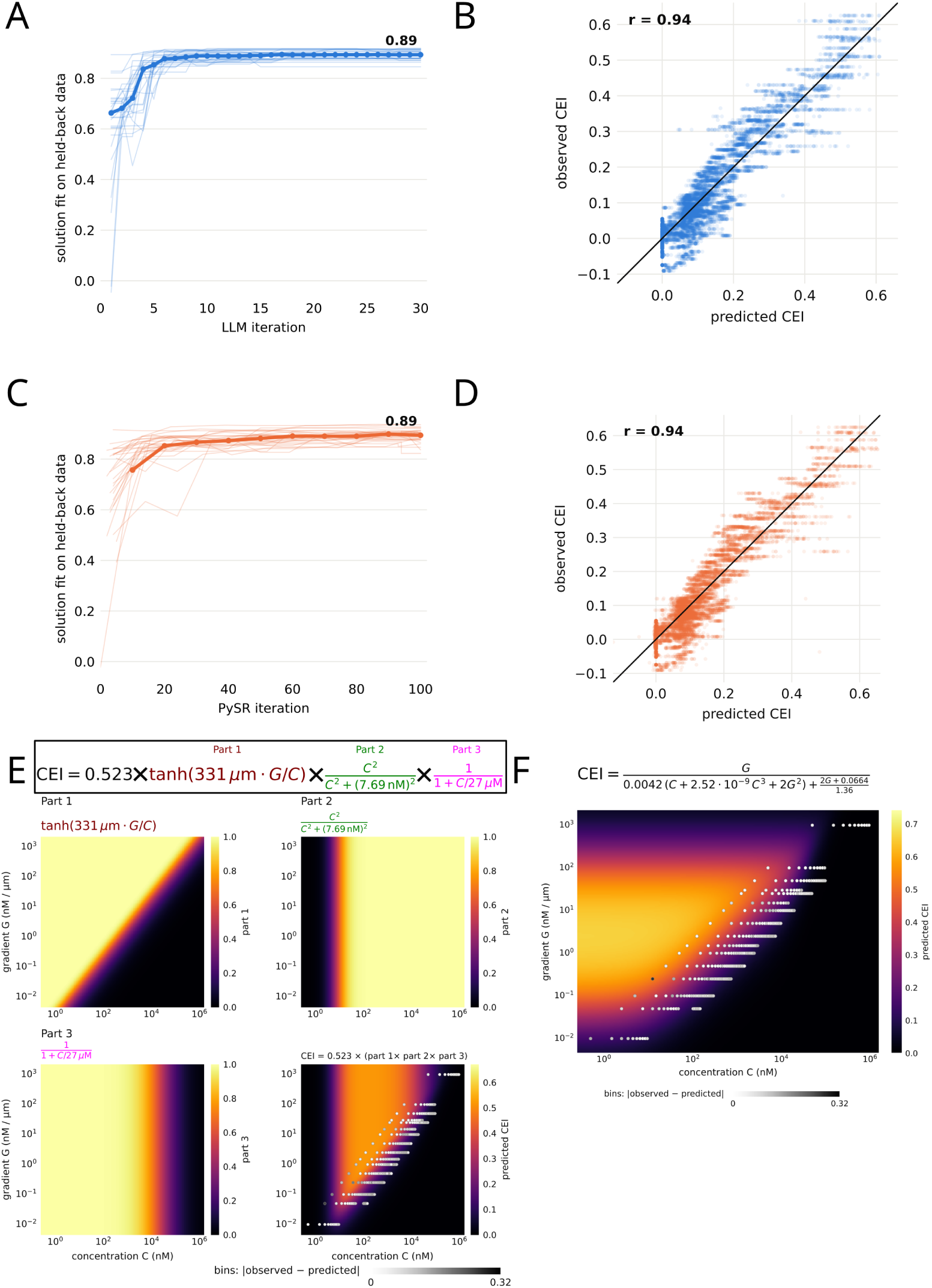
CEI predictions by LLM- and PySR-guided symbolic regression. A. LLM equation quality as given by fit on held-back data of the best LLM equation at each of 30 iterations, for all 30 data splits. Thin lines show individual runs, the thick line the median. B. Observed against predicted mean CEI for the 30 final LLM equations, each applied to all 400 bins. C, D. As A and B, but for PySR. E. A sample final LLM equation, split into three parts when written by the LLM, with the prediction of each part and of the full equation over concentration and gradient. *C* is in nM and *G* is in nM/µm. Dots show the bins of the dataset, shaded by the absolute difference between observed and predicted CEI (split 0 shown, see S1 Table). F. The final PySR equation for the same data split, shown as in E (see S2 Table).

### 2.4 Increasing the complexity penalty can simplify equations without losing accuracy

We returned to the CEI equations and examined the effect of the complexity penalty, to see whether better equations could be found with a weaker penalty, or simpler equations with a stronger one. We reran each search with a complexity penalty from 100 times weaker to 100 times stronger than originally. Lowering the penalty gave more complex equations, but no better fit, for both the LLM and PySR (Fig. 4A and 4B). Conversely, a stronger penalty gave simpler equations, but reduced their fit when pushed too far: with a 20- or 30-fold stronger penalty the fit on held-back data dropped to between roughly 0.5 and 0.85, and with a 100-fold stronger penalty several LLM searches ended at an equation without any predictive value, and several PySR searches at equations with a fit on held-back data around 0.2 (Fig. 4A and 4B).

However, at the intermediate level of a 10-fold stronger penalty, LLM equations on the same data splits were similar to those found before, but simpler. For example, on the same split as Fig. 2E:

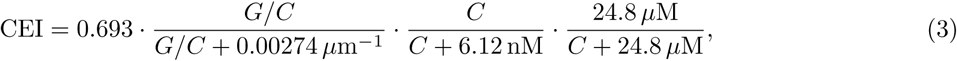

with a very small decrease in fit from 0.90 to 0.88. This equation retains all three parts found before, now each in the form of a simple saturating function with a single constant (Fig. 4C). PySR equations also became simpler, for example

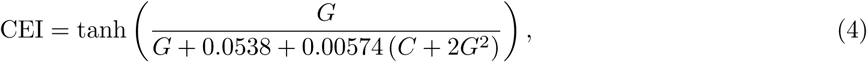

but did not become interpretable (Fig. 4D). The same patterns also held for speed (S8 Fig).

### 2.5 CEI equations are robust against different seeds and require minimal context

Finally, we examined what information and context the LLM requires to produce good equations for CEI. Every search starts from a seed equation, which was set to *G/C* in all previous searches. This may have pushed the LLM to consider *G/C* important, and so keep it in the equations. We therefore tried two alternative seed equations: one in which *C* and *G* only appear separately, and one in which CEI depends on the gradient only (Supplemental text 1). With either alternative seed equation the LLM equations were equally good (medians of 0.90 and 0.89), and all still contained *G/C* (Fig. 5A). The overall shape of the median-performing equations was also unchanged (Fig. 5B).

We next examined how much of the biological context we gave the LLM was important. When we removed all references to biology from the prompt (Supplemental text 1), but still described the two inputs as a concentration and a gradient, performance was similar (median 0.89), but the median-performing equation no longer contained a rise in CEI at low concentrations (Fig. 5A and 5B). Only when we also removed the physical descriptions of the inputs, leaving two unlabelled variables C and G, did the LLM become consistently worse at generating equations (median 0.80), and 10 of its 30 final equations no longer contained *G/C* (Fig. 5A). The median equation also predicted high CEI over a wide range of concentrations, unlike the other prompts (Fig. 5B). Reintroducing just the word *Dictyostelium*, while keeping the inputs unlabelled, restored much of the performance (median 0.87) and the shape of the equation, including the rise at low concentrations (Fig. 5A and 5B).

**Figure 3:**
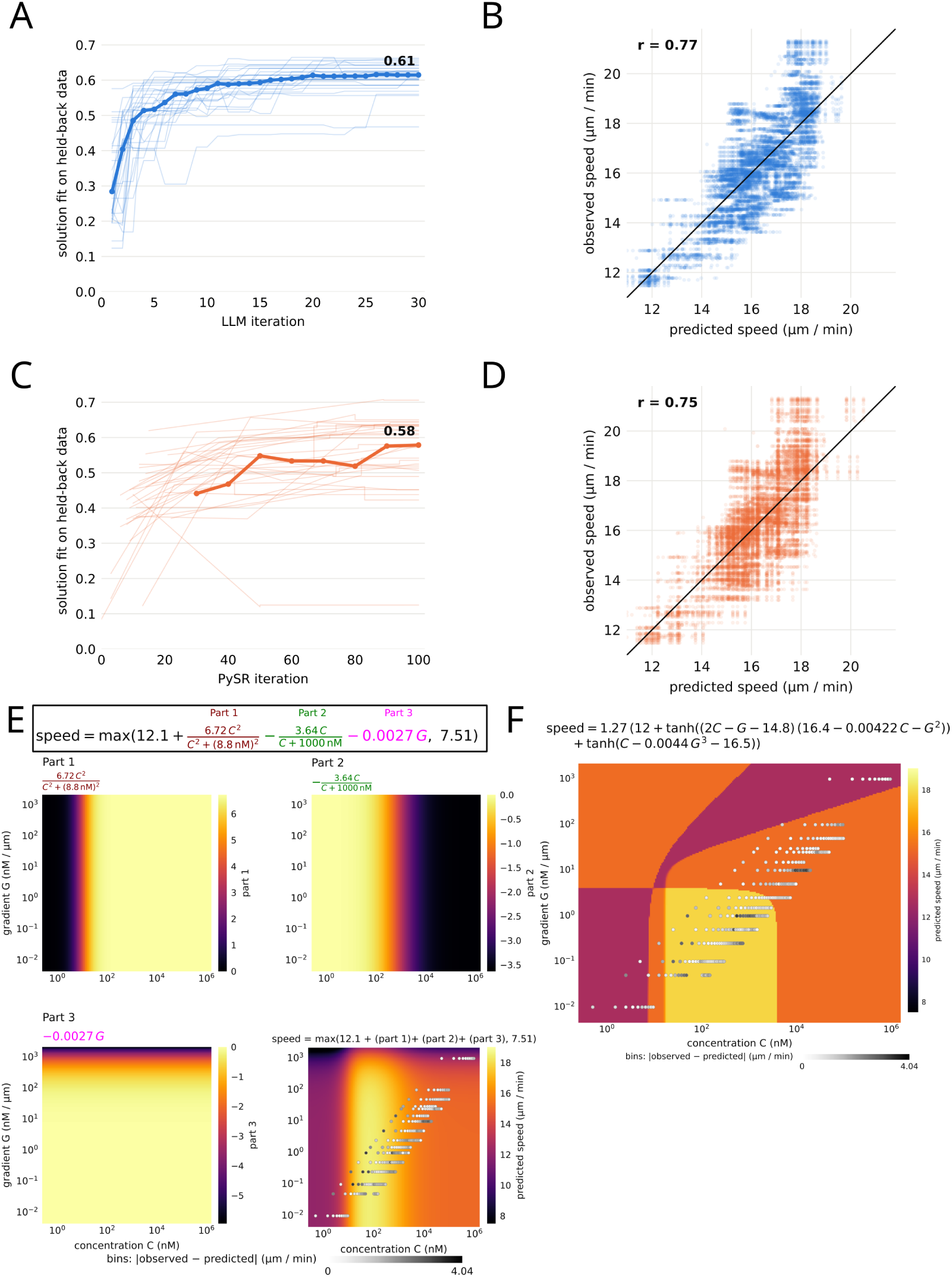
Speed predictions by LLM- and PySR-guided symbolic regression. A. Fit on held-back data of the best LLM equation for speed at each of 30 iterations, for all 30 data splits. Thin lines show individual runs, the thick line the median. B. Observed against predicted mean speed for the 30 final LLM speed equations, each applied to all 400 bins (*n* = 30 × 400). C, D. As A and B, but for PySR. E. A sample LLM equation, split into the three parts the LLM wrote it as, with the prediction of each part and of the full equation over concentration and gradient. Dots show the bins of the dataset, shaded by the absolute difference between observed and predicted speed (split 0 shown, see S3 Table). F. A sample PySR equation for the same data split, shown as in E (see S4 Table).

**Figure 4:**
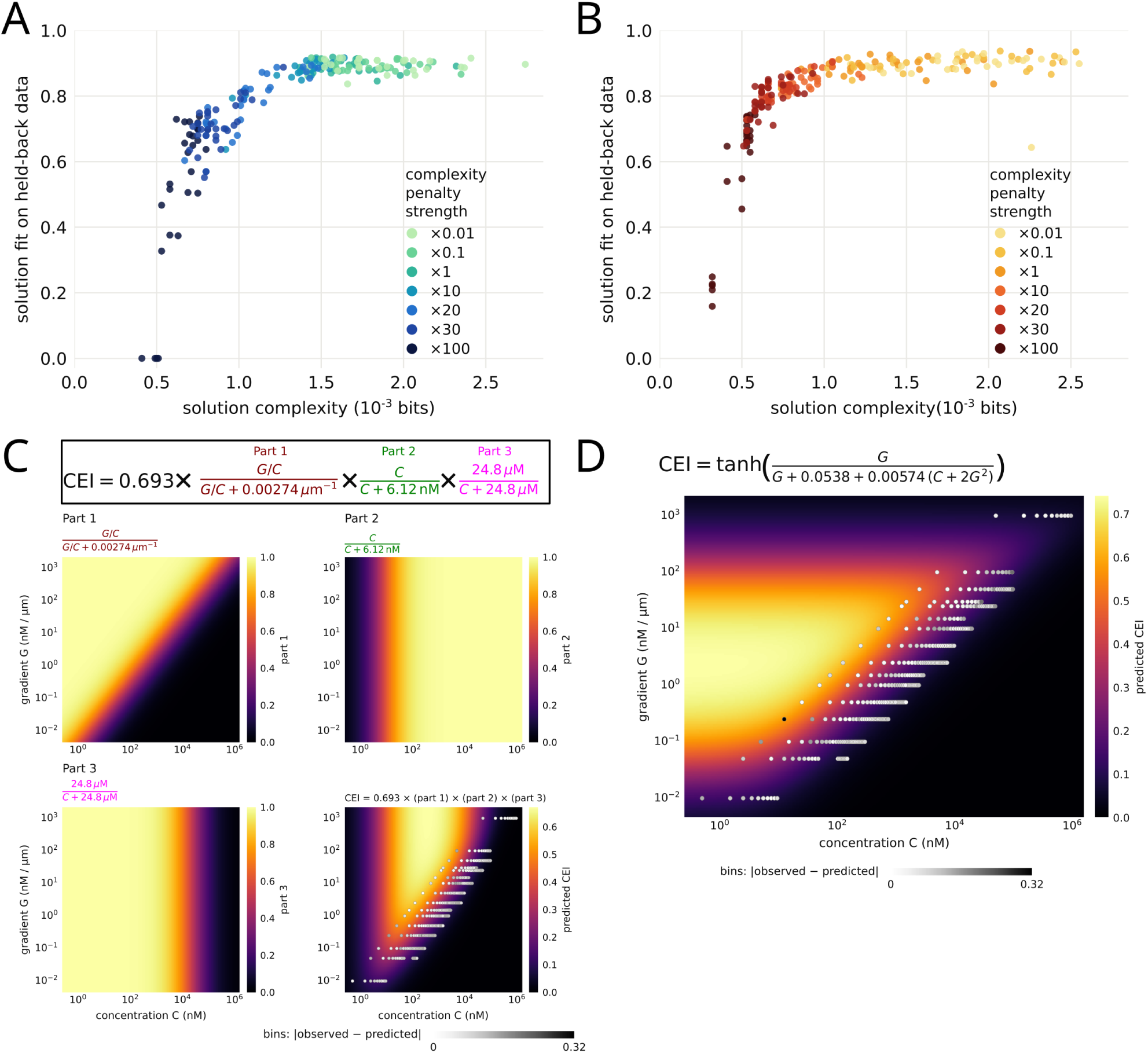
Equations become simpler with higher complexity penalties. A. Fit on held-back data of the final LLM CEI equations against their complexity, measured as the penalty they would receive at the original penalty strength (×1). Colours indicate the strength of the penalty used during the search. B. As A, but for PySR. C. A sample LLM equation found with a 10-fold stronger complexity penalty on the same data split as Fig. 2E and 2F, shown as in Fig. 2E. D. A sample PySR equation found with a 10-fold stronger complexity penalty on the same data split, shown as in Fig. 2F.

**Figure 5:**
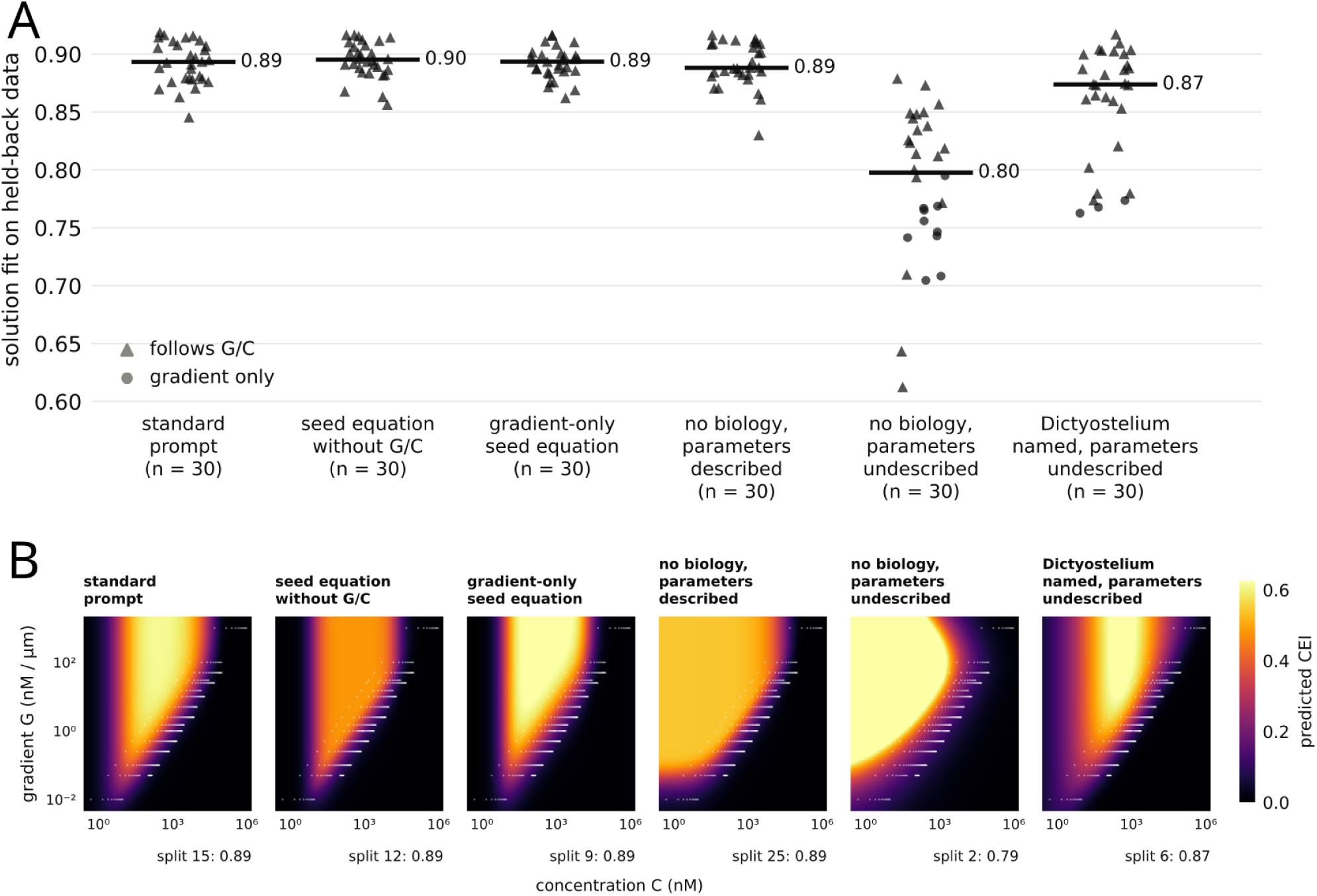
CEI equation quality and shape with different initialisations. A. Fit on held-back data of the final LLM CEI equations for the standard prompt and five alternative initialisations (*n* = 30 splits each; prompts in S1 Text). Triangles indicate equations that contain *G/C*, circles equations that depend on the gradient only. Horizontal lines show medians. B. Predicted CEI over concentration and gradient for the median-performing equation of each set, with its data split and fit on held-back data. Dots show the bins of the dataset.

## 3 Discussion

### 3.1 Interpretation of the CEI equations

In summary, we find that LLM-guided symbolic regression produces equations that fit chemotactic efficiency as well as those from traditional symbolic regression, but that the LLM equations are far more mechanistic and biologically explainable. The LLM CEI equations in particular are biologically interpretable, and typically consist of three parts: a rise at low concentrations, a fall at high concentrations, and an increase with *G/C*. The low-concentration rise could represent a minimum number of receptors that need to be occupied for the cell to engage in directed motion. Notably, it does not match a standard binding curve, as it saturates at far lower concentrations than expected from the estimated *K_d_* of Sp-cAMPS for the cAMP receptor of 1000 nM [8]. For example, the equation in Fig. 4C implies a half-maximum at 6.12 nM, where fewer than 1% of receptors are occupied. The high-concentration fall could represent receptor saturation at very high concentrations, where too few unbound receptors remain to sense the gradient. The half-maximum for this curve is much higher than the estimated *K_d_*, for example a half-maximum at 24.8 µM in Fig. 4C. The final component, the *G/C* ratio, is known as Weber’s law, which is common in sensory systems and has previously been suggested as important for *Dictyostelium* gradient detection [20].

### 3.2 The role of context

We’ve shown that the LLM requires some context to create good equations, specifically the LLM must know either that the problem concerns gradients and concentrations, or that it involves *Dictyostelium* chemotaxis. As we run the LLM without any memory other than the prompt and three previous equations with their feedback, very little information is transferred between rounds. Thus, the LLM must be using information it learned during training and associates with the context it has to come up with these equations. This is what makes the output equations interpretable: the LLM writes equations from parts that it associates with receptor activation, desensitisation, and gradient sensing, and distinguishes them accordingly. It does also run the risk that the LLM does not come up with truly novel forms, as it may favour forms that are common in the literature it was trained on. However, if such novel forms existed and fitted the data substantially better, we would have expected the naive PySR search to come up with at least an uninterpretable equation that fitted better. The fact that PySR, which uses no prior knowledge, converged to the same fit suggests that the LLM equations capture most of the variation in CEI that can be explained by concentration and gradient.

### 3.3 Limitations and future work

Our setup has several limitations. Firstly, we used only one mid-sized LLM and one classical symbolic regression method. Larger or differently trained LLMs may propose other forms, and other symbolic regression methods may produce more readable equations than PySR. Secondly, although ChemoTrack is larger than any dataset previously used in this field, it remains noisy, in particular for speed. Thirdly, both the LLM and PySR searches are stochastic, and a more thorough search may still find better equations. As we have used a publicly available LLM and made our code publicly available, these methods could be adapted easily to other LLMs, other symbolic regression methods, or to different data sets entirely. Finally, the predictions of our equations should be tested through additional experiments, particularly in the regions where the LLM and PySR predictions differ. These regions, very steep gradients at intermediate concentrations and steep gradients at very low concentrations, are not reachable in the current chamber geometry, in which the concentration at any point is at least the gradient times the distance from the low-concentration edge. Testing them will therefore require devices that create steeper gradients over shorter distances. We anticipate that the same approach can be applied to other chemotactic cells and attractants, and to other quantitative datasets in cell biology where large amounts of data are available but mechanistic equations are not.

## 4 Methods

Code for each part is available at https://github.com/DMvers/Chemo-Eq

### 4.1 Data preparation

#### 4.1.1 Tracking

We used the TIFF files from BioImage Archive S-BIAD3674[1]. These images were binned 2×2, giving a pixel size of 0.91 µm [1]. Cells were segmented using Cellpose-SAM [15, 16] with a model based on CPSAM and fine-tuned on *Dictyostelium* frames. Segmented cells were linked into tracks using Ultrack [17]. Eight positions, all from no-gradient control experiments, were not available online in full, so for these eight positions we instead used the original tracks.

#### 4.1.2 Segments and binning

We recreated the track segments and bins as in ChemoTrack [1]. In short, each track was cut into consecutive 5-frame segments and segments with a path of 15 µm or shorter were discarded, as were segments whose midpoint lay outside 50–950 µm of the bridge. For each segment we calculated speed as path length divided by duration, *θ* as the angle between the net displacement and the gradient, and CEI as straightness × cos *θ* [18]. Within each condition, segments were grouped in 100 µm bins along the bridge except the first and last bins (50–100 and 900–950 µm) which were half as long. Equations are fitted and scored on the means of these bins.

#### 4.1.3 Splitting

Per condition, 50% of bins were assigned to training, 25% to validation, and 25% to the held-back set. Where a quarter is not a whole number of bins, it was rounded up or down at random so that the proportions hold over all conditions. We drew 30 splits, each from its own fixed seed. We used the same splits for both the LLM and PySR.

#### 4.1.4 Held-back score

The quality of an equation is the share of the variation between held-back bin means that it explains, corrected for sampling noise in those means:

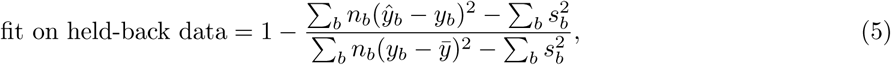

with *y_b_* the observed mean of held-back bin *b*, *n_b_* its segment count, 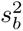 the variance of its segments (so that 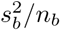 is the sampling variance of *y_b_*), *ŷ_b_* the prediction, and *ȳ* the segment-weighted mean. Subtracting the sampling variance compensates for noise, so that a score of 1 means every explainable difference between bins is captured.

### 4.2 LLM-guided search

#### 4.2.1 Model and setup

We used Qwen3.8-27B [19], an open-weight model, served locally with vLLM [21] on one NVIDIA A100 (80 GB) GPU, with thinking mode off. We used the model card’s recommended non-thinking sampling settings: temperature 0.7, top-*p* 0.8, top-*k* 20, min-*p* 0, and presence penalty 1.5, with at most 4,000 tokens per reply. The LLM writes candidate equations as short Python functions for which an outside fitter then fits their constants, scores them on validation data, and feeds a selection of equations and outcomes back into the next prompts. Each search keeps one population of up to 20 programs, started from a seed program, and runs for 30 iterations of 8 proposals each (240 proposals per search). To save on computation time, fitting of iteration *k* overlaps with the writing of iteration *k* + 1, so prompts lag one iteration behind. Each setup was run once per split, with random seed *r* for split *r*.

#### 4.2.2 Prompt

Each prompt (full text in supplemental text 1) consists of a fixed system message, asking for compact, mechanistically interpretable models written as vectorised NumPy functions, and a user message that describes the problem, inputs, and rules. Finally, the message contains three earlier equations and their fits, except for the first two iterations where only a single seed equation and its fit will be shown. These three programs are drawn, by rank, from the top 20 previously best-scoring equations and each shown with its code, validation score, training gain, number of constants and nodes, and fitted constants. For the best of the three, the prompt also contains a table of observed against predicted mean CEI (or speed) on the training data. The LLM is never shown raw data or held-back scores (the “held-out score” in the prompt is the validation score).

The seed program for CEI was CEI = *p*_0_ *G/C* (0 where *G* = 0), and for speed a single constant. For the alternative CEI seeds (Fig. 5) we used *p*_0_(1 *−* 0.001*/G −* 0.1*/C*), which contains no ratio of *G* and *C*, and *p*_0_(1 *−* exp(*−G/p*_1_)), which contains no concentration.

#### 4.2.3 Fitting

Constants are fitted by maximum likelihood on the training bin means, with every bin counting equally. For CEI, each bin mean is scored with the maximum-entropy density on [−1, 1] with the predicted mean (∝ exp(*κ*·CEI)); for speed, with a gamma distribution with shape 4 around the predicted mean. Fitting uses L-BFGS-B from 4 starts, each run for at most 150 iterations: the program’s own starting values, and 3 points spread log-uniformly over ±1.5 decades around them, keeping their signs. The best result is then polished with Nelder–Mead, for at most 100 iterations per constant. Equations that take more than 900 s to fit are rejected.

#### 4.2.4 Scoring

The complexity penalty is 10*^−^*^4^ bits per fitted constant plus 10*^−^*^5^ bits per syntax-tree node (penalty ×1). Functions other than exp and log count as the number of nodes needed to write them with exp, log and arithmetic. A full list of additional function costs is in supplemental text 2. For Fig. 4 and Fig. S8 the same penalty was scaled from ×0.01 to ×100. The score of an equation is then its mean log-likelihood gain on the validation bins, in bits per bin, over a null model (CEI = 0; for speed, the mean speed of the data, 16.4 µm/min), minus the complexity penalty.

#### 4.2.5 Final selection

The outcome of a search is the equation with the highest validation score among all proposals and the seed program, with its constants as fitted on the training data. This one program is then scored once on the held-back bins (Eq 5), which are not used during search and selection.

### 4.3 PySR baseline

PySR [11] was run on exactly the same bins, splits, likelihood, penalty and selection rule as the LLM, so that the two methods differ only in how candidate equations are proposed and the number of iterations performed, as PySR is run to 100 iterations instead of 30. In PySR, proposals come from mutation and crossover of expression trees rather than from a language model. The size costs and parsimony coefficient were set so that PySR ranks expressions by likelihood minus the same complexity penalty as the LLM.

Every expression in PySR’s hall of fame (the best expression at each size) was converted to a program of the same form as those written by the LLM, model(C, G, p), with PySR’s constants as *p*, and scored exactly like an LLM proposal. As for the LLM, the highest-scoring program is the answer of the search, and is scored once on the held-back bins with its constants fitted on the training data.

### 4.4 Data availability

The code is available at https://github.com/DMvers/Chemo-Eq. All final equations generated by the LLM are included as supplemental file 1. The ChemoTrack images are available from the BioImage Archive under accession number S-BIAD3674 https://www.ebi.ac.uk/biostudies/bioimages/studies/S-BIAD3674.

## 4.5 Acknowledgements

We wish to thank Devi Prasad Panigrahi for help in analysing the Chemotrack dataset and Daniel Watson for suggestions on LLM prompts.

## Supporting information

### Supporting figures

**S1 Fig.**
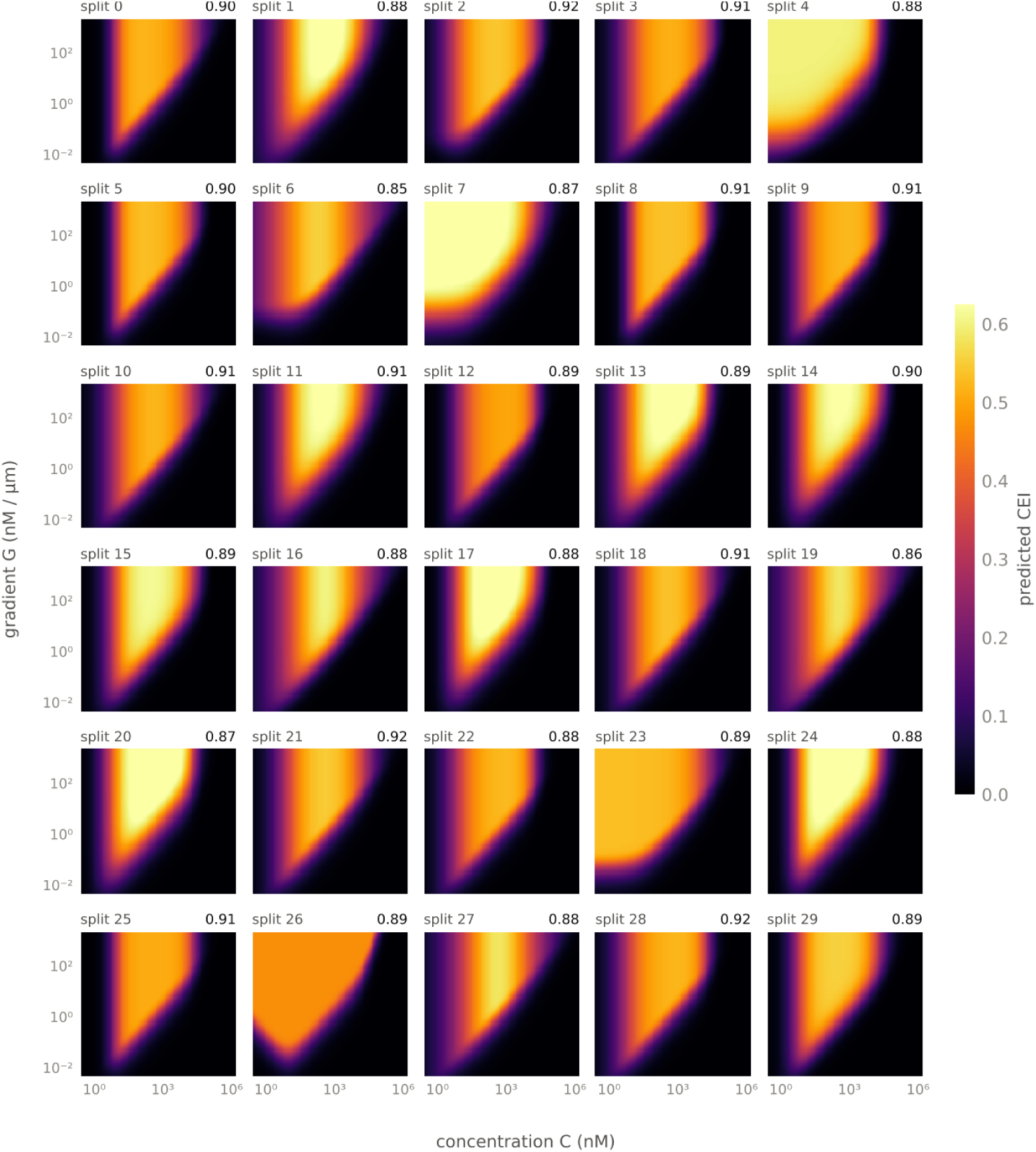
CEI predictions of the LLM-guided symbolic regression for every data split. Predicted CEI over concentration and gradient for the final equation of each of the 30 splits, with the complexity penalty at *×*1.

**S2 Fig.**
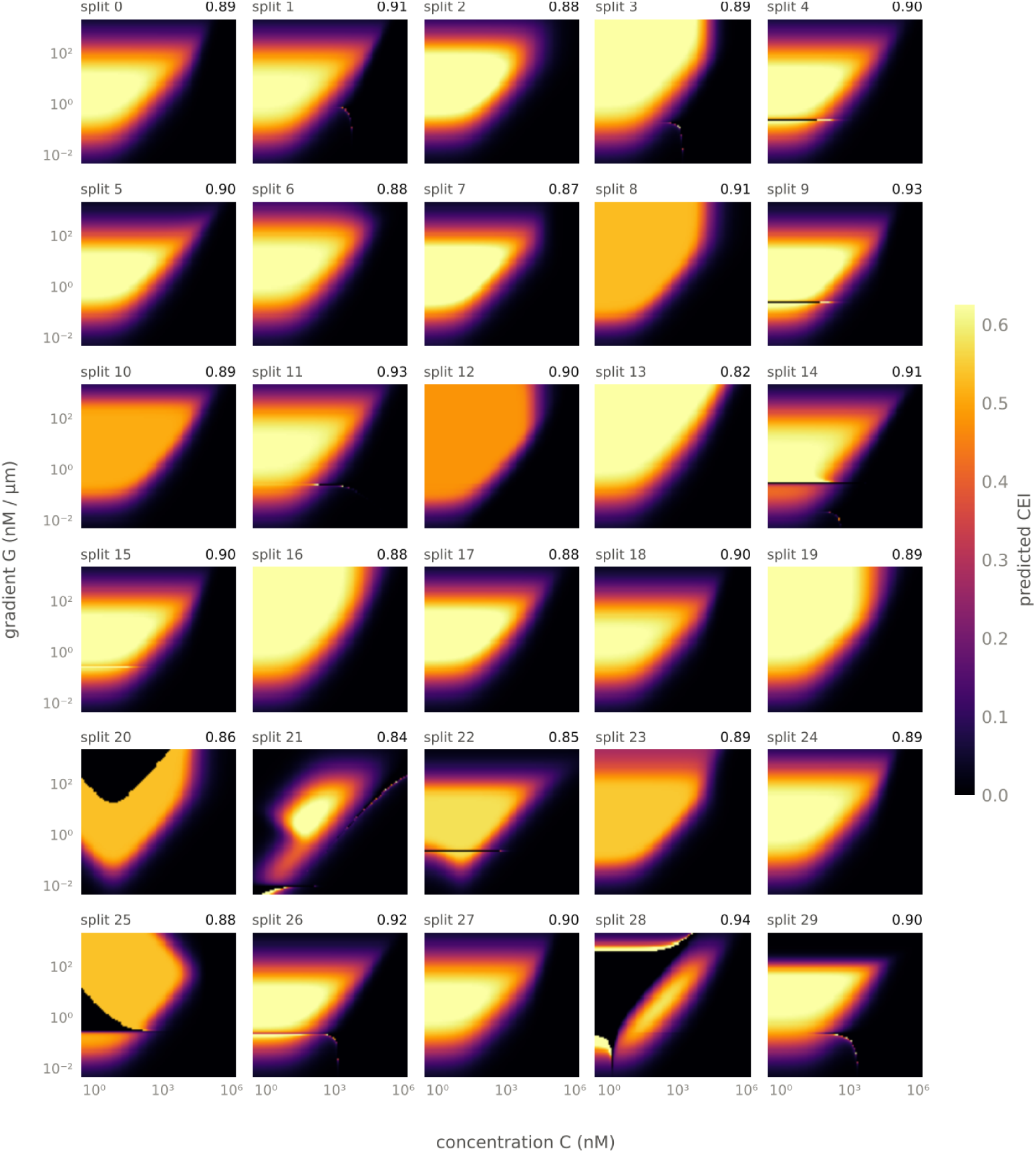
CEI predictions of PySR for every data split. As S1 Fig, but for PySR.

**S3 Fig.**
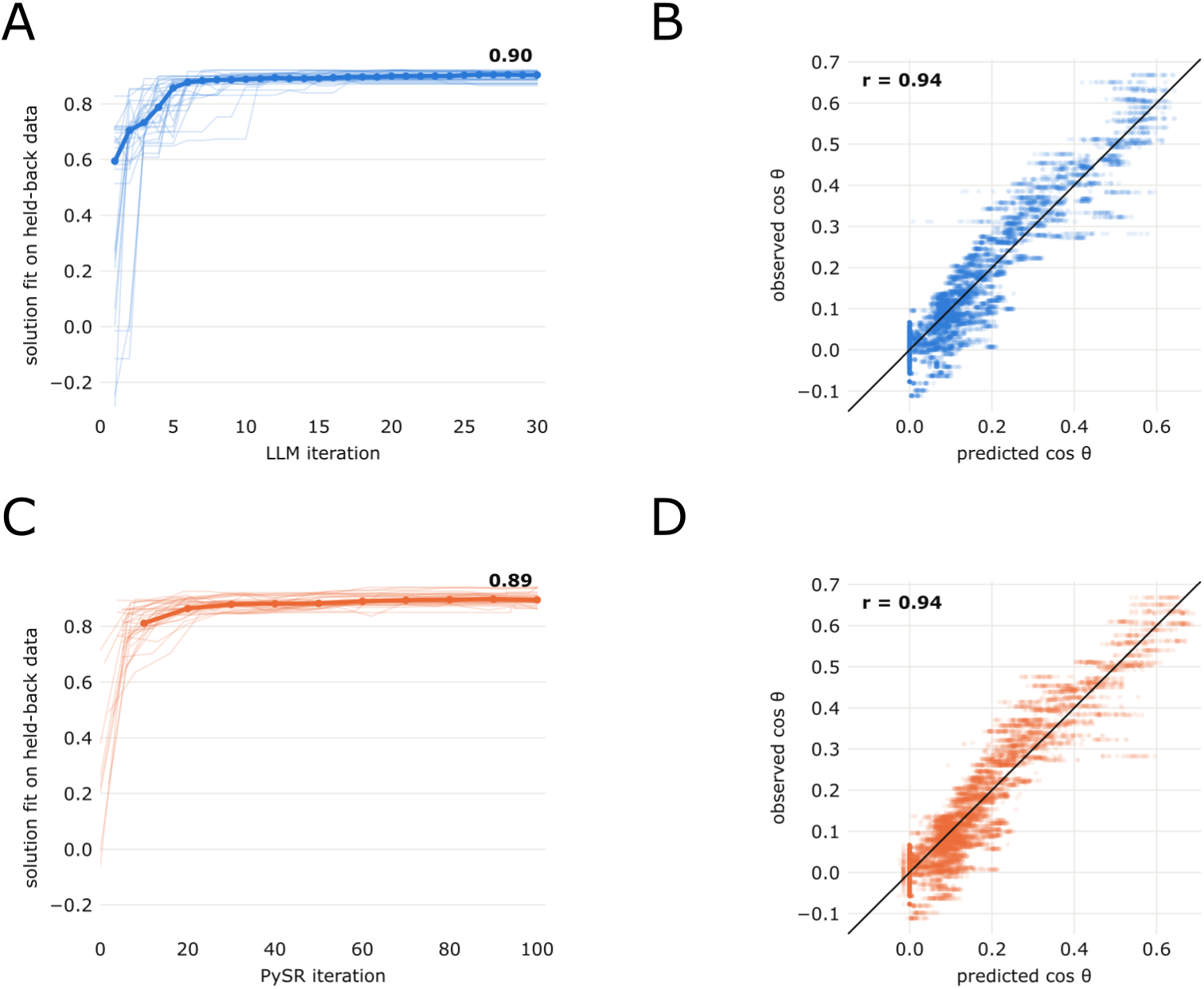
cos *θ* predictions by LLM- and PySR-guided symbolic regression. A. Fit on held-back data of the best LLM equation for cos *θ* at each of 30 iterations, for all 30 splits. B. Observed against predicted mean cos *θ* for the 30 final LLM equations, each applied to all 400 bins. C, D. As A and B, but for PySR.

**S4 Fig.**
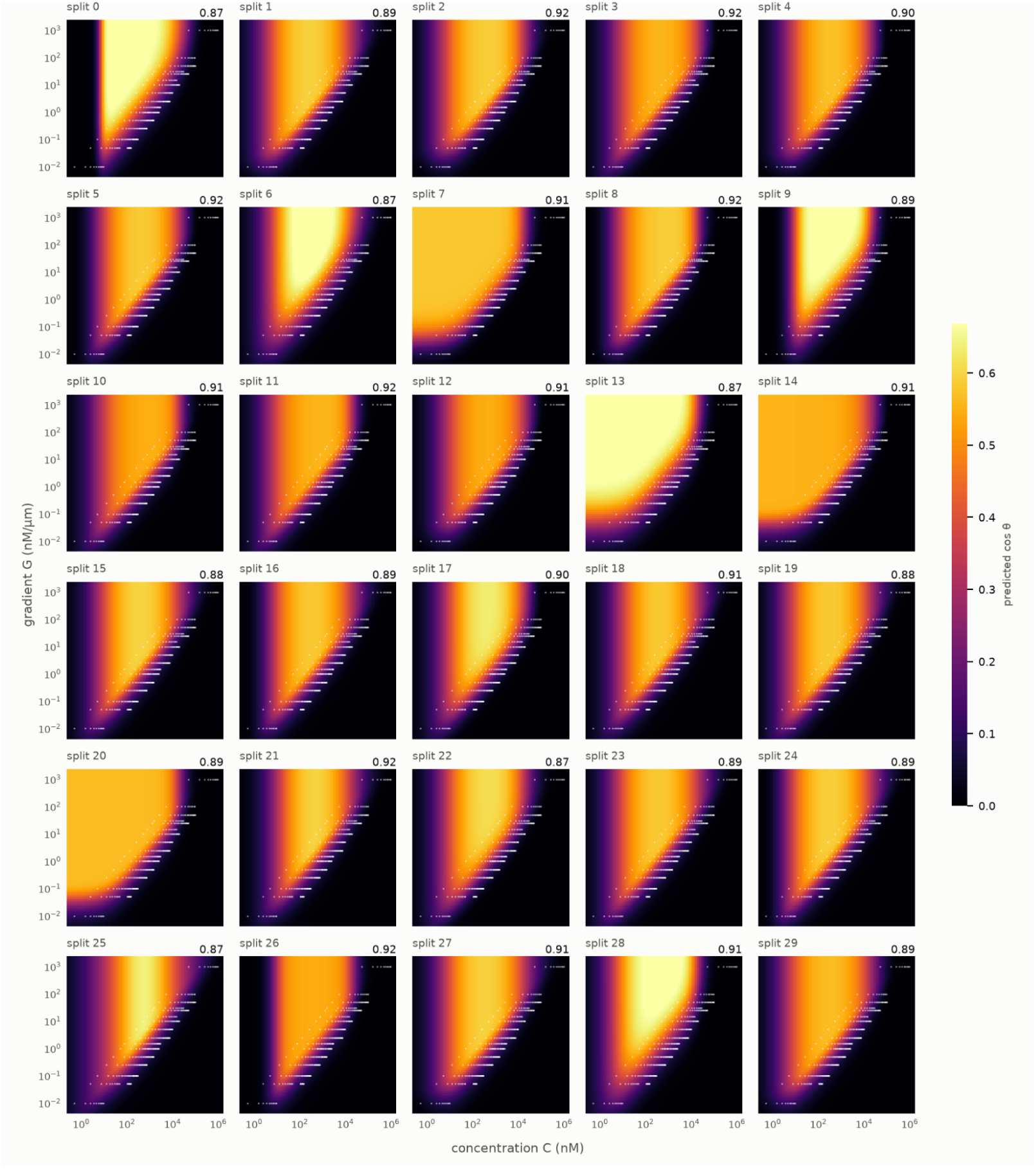
cos *θ* predictions of the LLM-guided symbolic regression for every data split. As S1 Fig, but for cos *θ*. Numbers in the upper right give the fit on held-back data of each equation.

**S5 Fig.**
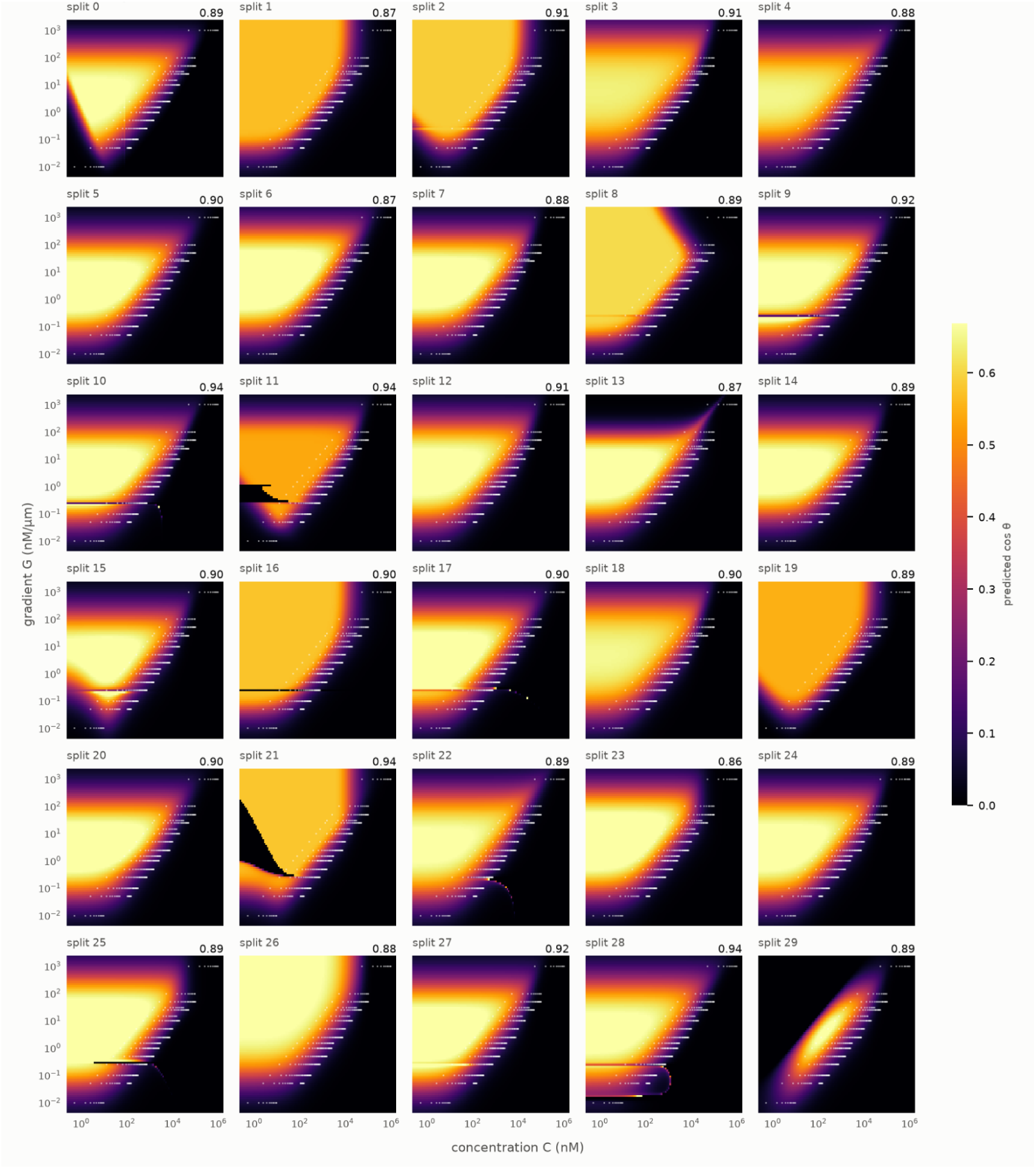
cos *θ* predictions of PySR for every data split. As S2 Fig, but for cos *θ*. Numbers in the upper right give the fit on held-back data of each equation.

**S6 Fig.**
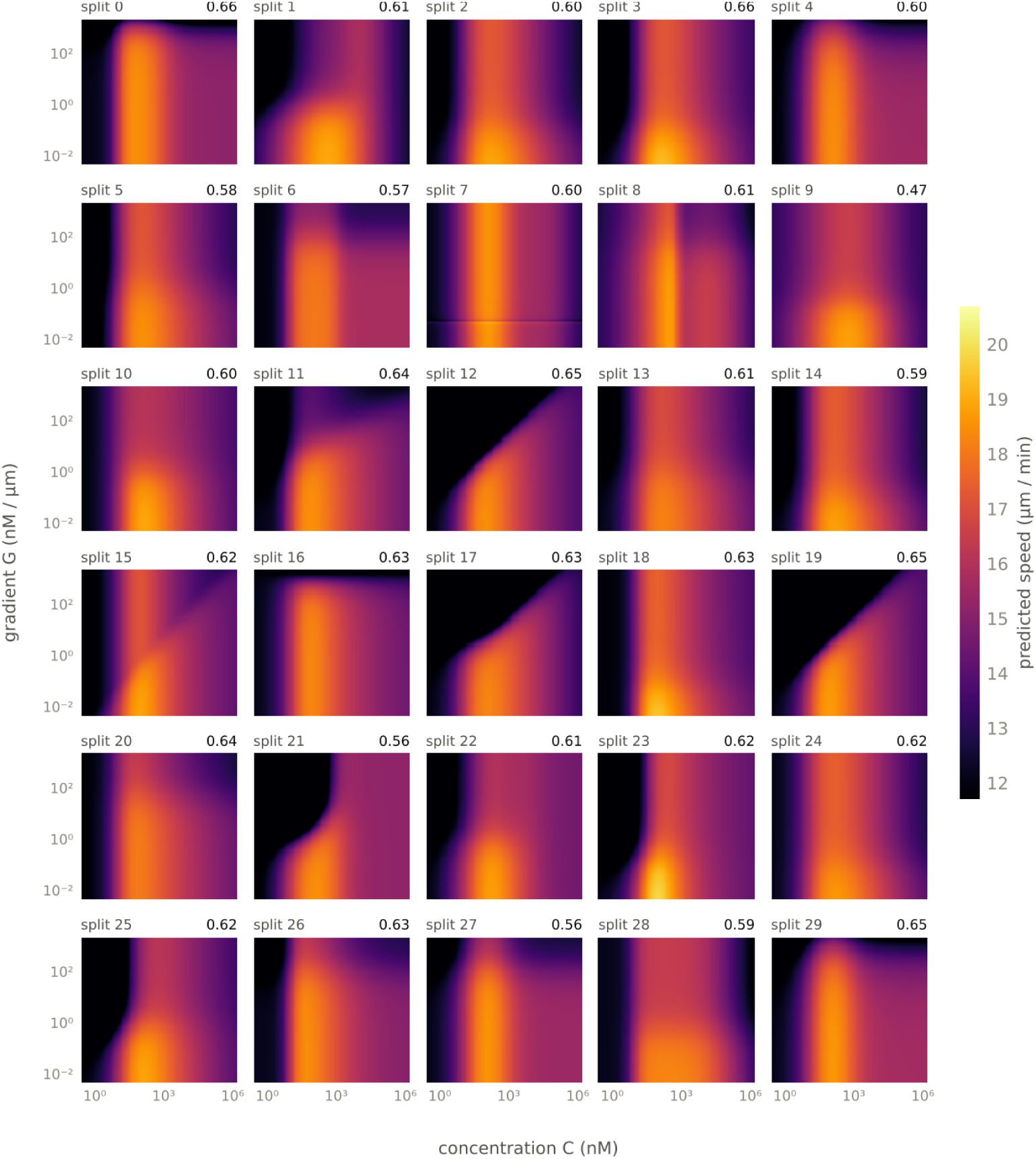
Speed predictions of the LLM-guided symbolic regression for every data split. As S1 Fig, but for speed.

**S7 Fig.**
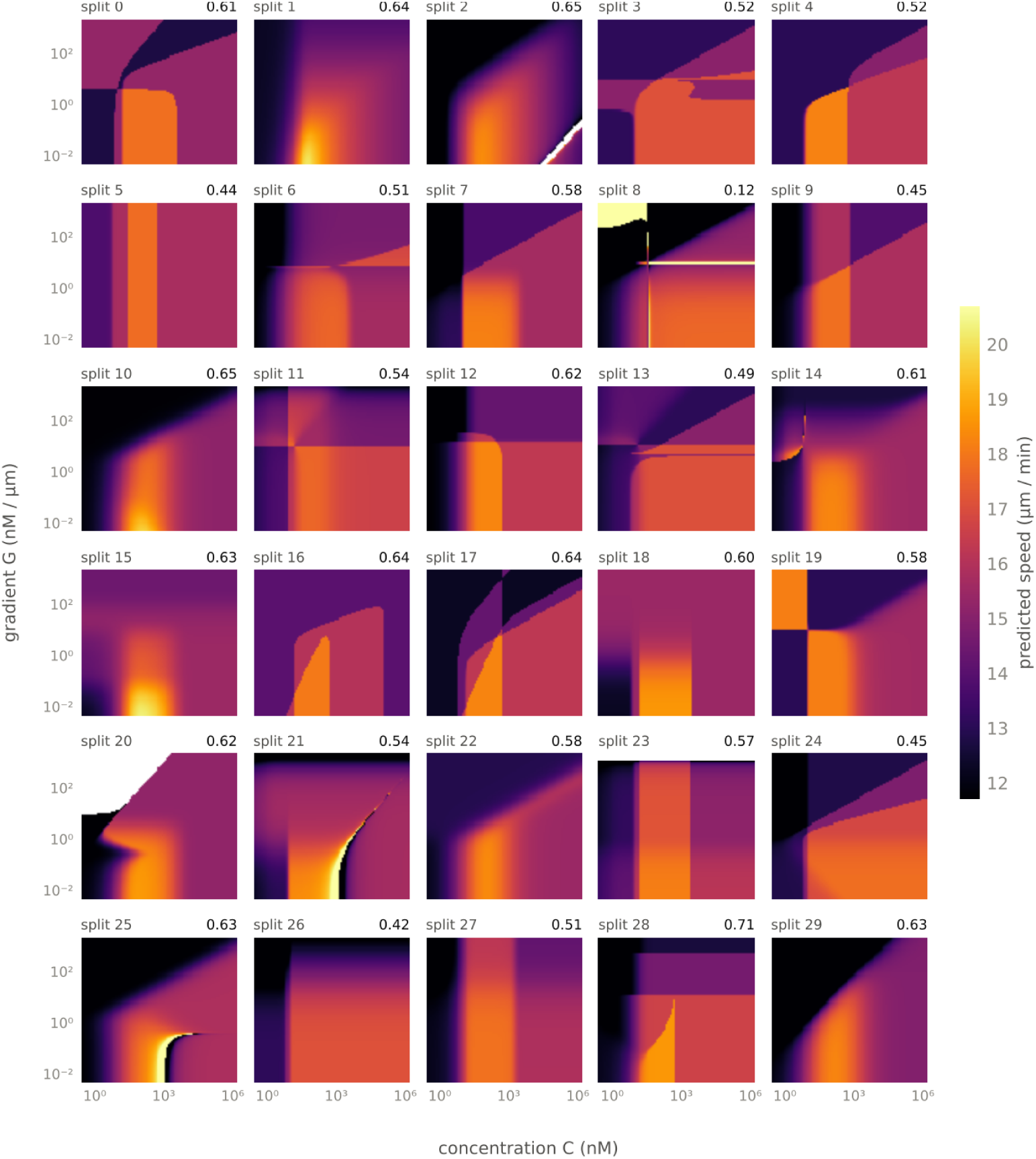
Speed predictions of PySR for every data split. As S2 Fig, but for speed.

**S8 Fig.**
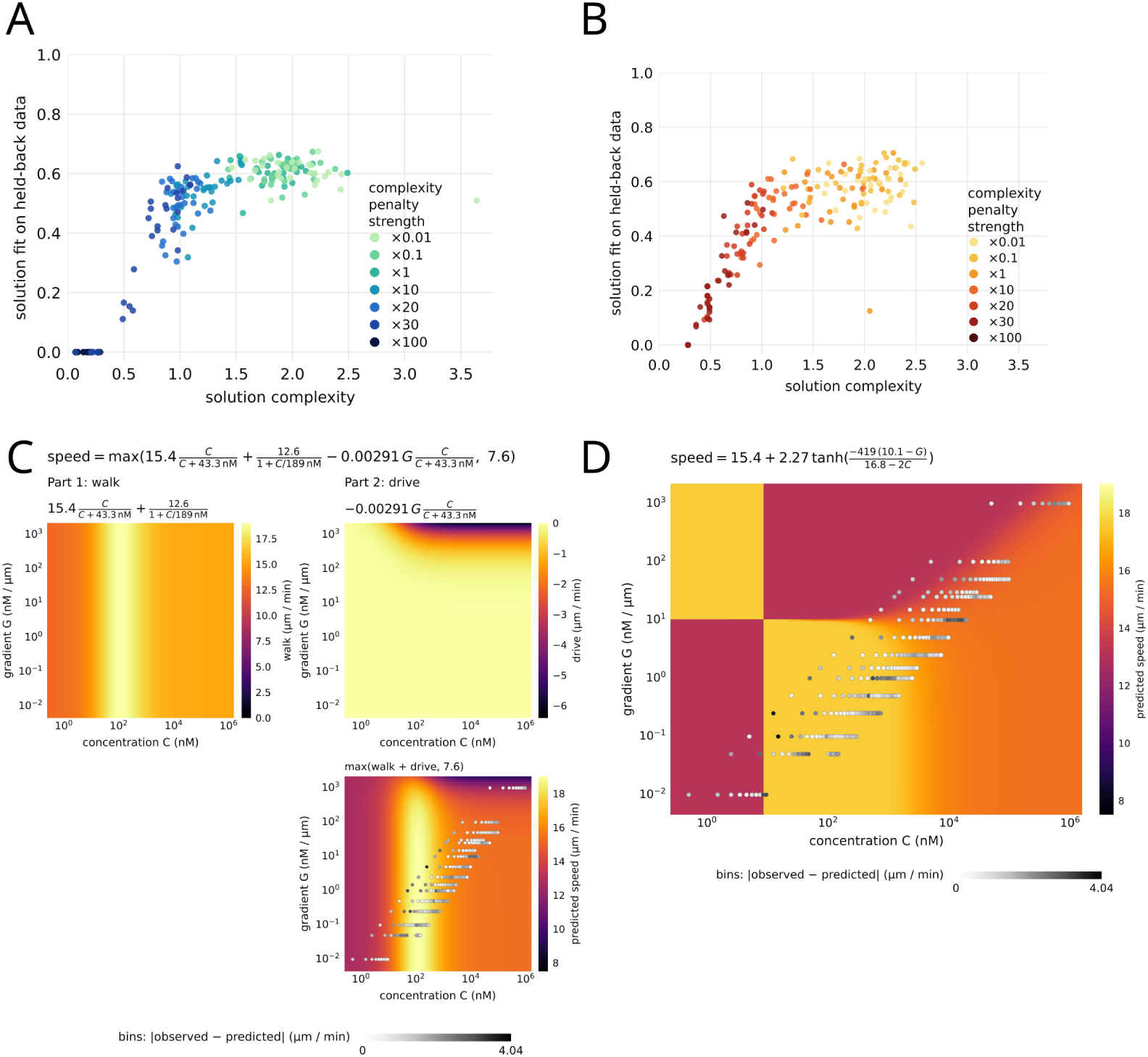
Speed equations become simpler with higher complexity penalties. A. Fit on held-back data of the final LLM speed equations against their complexity, measured as the penalty they would receive at the original penalty strength (×1). Colours indicate the strength of the penalty used during the search. B. As A, but for PySR. C. A sample LLM speed equation found with a 10-fold stronger complexity penalty, on the same data split as Fig. 3E and 3F. D. A sample PySR speed equation found with a 10-fold stronger complexity penalty, on the same data split.

**S1 Table.** LLM equations for CEI. Final equation of one run on each of the 30 data splits. Each equation is clipped to [−0.995, 0.995]. Variable names are as written by the LLM. The last line gives the predicted CEI. *C* in nM, *G* in nM/µm.

|  |  |
|---|---|
| **Split 0** | *C_safe* = max(1 · 10<sup>-9</sup>, *C*)<br>*rel_g* = *G*/*C_safe*<br>*steer* = tanh(331 · *rel_g*)<br>*act* = *C_safe*<sup>2</sup>/(*C_safe*<sup>2</sup> + 59.1)<br>*inh* = 1/(*C_safe*/2.7 · 10<sup>4</sup> + 1)<br>*cei* = 0.523 · *act* · *inh* · *steer* |
| **Split 1** | *C_safe* = max(1 · 10<sup>-6</sup>, *C*)<br>*rel_grad* = *G*/*C_safe*<br>*grad_resp* = *rel_grad*/(*rel_grad* + 2.74 · 10<sup>-3</sup>)<br>*act* = 0.261 · *C_safe*<sup>0.767</sup><br>*desat* = 2.17 · 10<sup>4</sup>/(*C_safe* + 2.17 · 10<sup>4</sup>)<br>*sens* = *act* · *desat*/(*act* + 1)<br>*cei* = 0.707 · *grad_resp* · *sens* |
| **Split 2** | *C_safe* = max(1 · 10<sup>-9</sup>, *C*)<br>*steer* = tanh(326 · *G*/(*C_safe* + 10))<br>*sens* = (*C_safe* · *e*<sup>-*C_safe*/2.95·10<sup>4</sup></sup>)/(*C_safe* + 3.75)<br>*cei* = 0.554 · *sens* · *steer* |
| **Split 3** | *c_safe* = max(1 · 10<sup>-9</sup>, *C*)<br>*act* = *C*/(*C* + 5.8)<br>*desens* = *e*<sup>-*C*/3.6·10<sup>4</sup></sup><br>*rel_grad* = *G*/*c_safe*<br>*sat* = 1 - 2/(*e*<sup>672·*rel_grad*</sup> + 1)<br>*cei* = 0.527 · *act* · *desens* · *sat* |
| **Split 4** | *C_safe* = max(1 · 10<sup>-6</sup>, *C*)<br>*rel_grad* = *G*/*C_safe*<br>*abs_sense* = *G*/(*G* + 0.0276)<br>*inh* = 1/(2.86 · 10<sup>-9</sup> · *C_safe*<sup>2</sup> + 1)<br>*steer* = *rel_grad*/(*rel_grad* + 2.11 · 10<sup>-3</sup>)<br>*cei* = 0.6 · *abs_sense* · *inh* · *steer* |
| **Split 5** | *C_safe* = max(1 · 10<sup>-9</sup>, *C*)<br>*rel_grad* = *G*/*C_safe*<br>*grad_signal* = tanh(319 · *rel_grad*)<br>*hill* = (*C_safe*/8.29)<sup>2</sup><br>*activation* = *hill*/(*hill* + 1)<br>*decay* = *e*<sup>-*C_safe*/3.29·10<sup>4</sup></sup><br>*cei* = 0.535 · *activation* · *decay* · *grad_signal* |
| **Split 6** | *C_safe* = max(1 · 10<sup>-9</sup>, *C*)<br>*log_c* = log(*C_safe*/192)<br>*sens* = *e*<sup>-*log_c*<sup>2</sup>/35.4</sup><br>*rel_grad* = *G*/(*C_safe* + 32.3)<br>*sat* = tanh(340 · *rel_grad*)<br>*cei* = 0.557 · *sat* · *sens* |
| **Split 7** | *C_safe* = max(1 · 10<sup>-6</sup>, *C*)<br>*r* = *G*/(*C_safe* + 27.8)<br>*act* = *r*/(*r* + 2.34 · 10<sup>-3</sup>)<br>*gate* = 1.95 · 10<sup>4</sup>/(*C_safe* + 1.95 · 10<sup>4</sup>)<br>*cei* = 0.668 · *act* · *gate* |
| **Split 8** | *C_safe* = max(1 · 10<sup>-9</sup>, *C*)<br>*log_grad* = *G*/*C_safe*<br>*steer* = tanh(312 · *log_grad*)<br>*hill* = *C_safe*<sup>2</sup>/(*C_safe*<sup>2</sup> + 63.2)<br>*inh* = 1/(2.22 · 10<sup>-9</sup> · *C_safe*<sup>2</sup> + 1)<br>*cei* = 0.536 · *hill* · *inh* · *steer* |
| **Split 9** | *c_safe* = max(1 · 10<sup>-9</sup>, *C*)<br>*act* = (0.15 · *c_safe*<sup>2</sup>)/((0.388 · *c_safe* + 1)<sup>2</sup>)<br>*des* = 1/(2.61 · 10<sup>-9</sup> · *c_safe*<sup>2</sup> + 1)<br>*steer* = tanh(338 · *G*/*c_safe*)<br>*cei* = 0.528 · *act* · *des* · *steer* |
| **Split 10** | *C_safe* = max(1 · 10<sup>-9</sup>, *C*)<br>*K*1 = max(1 · 10<sup>-6</sup>, 6.65)<br>*K*2 = max(1 · 10<sup>-6</sup>, 2.49 · 10<sup>4</sup>)<br>*sens* = *C_safe*/((*C_safe* + *K*1) · (*C_safe* + *K*2))<br>*rel_grad* = *G*/*C_safe*<br>*resp* = tanh(340 · *rel_grad*)<br>*cei* = 1.34 · 10<sup>4</sup> · *resp* · *sens* |
| **Split 11** | *C_safe* = max(1 · 10<sup>-9</sup>, *C*)<br>*act* = *C_safe*/(*C_safe* + 5.84)<br>*sens* = 2.4 · 10<sup>4</sup>/(*C_safe* + 2.4 · 10<sup>4</sup>)<br>*S* = *act* · *sens*<br>*rel_grad* = *G*/*C_safe*<br>*steer* = *rel_grad*/(*rel_grad* + 2.47 · 10<sup>-3</sup>)<br>*cei* = 0.658 · *S* · *steer* |
| **Split 12** | *c_safe* = max(1 · 10<sup>-6</sup>, *C*)<br>*act* = (*c_safe*/(*c_safe* + 3.7))<sup>2</sup><br>*desat* = 1/(2.37 · 10<sup>-9</sup> · *c_safe*<sup>2</sup> + 1)<br>*sens* = *act* · *desat*<br>*rel_grad* = *G*/*c_safe*<br>*steer* = tanh(363 · *rel_grad*)<br>*cei* = 0.506 · *sens* · *steer* |
| **Split 13** | *C_safe* = max(1 · 10<sup>-9</sup>, *C*)<br>*act* = *C_safe*/(*C_safe* + 4.75)<br>*des* = 1/(2.37 · 10<sup>-9</sup> · *C_safe*<sup>2</sup> + 1)<br>*rel_grad* = *G*/*C_safe*<br>*drive* = *rel_grad*/(*rel_grad* + 2.75 · 10<sup>-3</sup>)<br>*cei* = 0.667 · *act* · *des* · *drive* |
| **Split 14** | *C_safe* = max(1 · 10<sup>-9</sup>, *C*)<br>*rel_grad* = *G*/(*C_safe* + 1)<br>*resp* = (0.649 · *rel_grad*)/(\|*rel_grad*\| + 2.46 · 10<sup>-3</sup>)<br>*sens* = (*C_safe*/(*C_safe* + 2.67))<sup>2</sup> · *e*<sup>-*C_safe*/3.27·10<sup>4</sup></sup><br>*cei* = *resp* · *sens* |
| **Split 15** | *C_safe* = max(1 · 10<sup>-6</sup>, *C*)<br>*act* = (0.0869 · *C_safe*<sup>1.3</sup>)/((*C_safe*/6.54)<sup>1.3</sup> + 1)<br>*inh* = *e*<sup>-*C_safe*/3.39·10<sup>4</sup></sup><br>*rel_grad* = *G*/*C_safe*<br>*steer* = (*rel_grad*<sup>1.3</sup>)/(*rel_grad*<sup>1.3</sup> + 2.03 · 10<sup>-3</sup><sup>1.3</sup>)<br>*cei* = 0.624 · *act* · *inh* · *steer* |
| **Split 16** | *C_safe* = max(1 · 10<sup>-6</sup>, *C*)<br>*log_C* = log(*C_safe*)<br>*sens* = *e*<sup>(-36.2·(0.166·*log_C*-1)<sup>2</sup>)/23.9</sup><br>*rel_grad* = *G*/*C_safe*<br>*steer* = (*rel_grad*<sup>1.52</sup>)/(*rel_grad*<sup>1.52</sup> + 6.57 · 10<sup>-5</sup>)<br>*cei* = 0.602 · *sens* · *steer* |
| **Split 17** | *C_safe* = max(1 · 10<sup>-9</sup>, *C*)<br>*rg* = *G*/*C_safe*<br>*grad_sens* = *rg*/(*rg* + 3 · 10<sup>-3</sup>)<br>*act* = (0.111 · *C_safe*<sup>2</sup>)/((0.333 · *C_safe* + 1)<sup>2</sup>)<br>*inh* = *e*<sup>-*C_safe*/2.85·10<sup>4</sup></sup><br>*cei* = 0.722 · *act* · *grad_sens* · *inh* |
| **Split 18** | *Cs* = max(1 · 10<sup>-6</sup>, *C*)<br>*sens* = (2.15 · 10<sup>4</sup> · *Cs*)/((*Cs* + 7.42) · (*Cs* + 2.15 · 10<sup>4</sup>))<br>*drive* = tanh(333 · *G*/*Cs*)<br>*cei* = 0.557 · *drive* · *sens* |
| **Split 19** | *C_safe* = max(1 · 10<sup>-9</sup>, *C*)<br>*logC* = log(*C_safe*)<br>*sens* = *e*<sup>-1.41·(0.168·*logC*-1)<sup>2</sup></sup><br>*r* = *G*/*C_safe*<br>*K* = max(1 · 10<sup>-6</sup>, 1.74 · 10<sup>-3</sup>)<br>*n* = max(0.1, 1.59)<br>*grad_resp* = (*r*/*K*)<sup>*n*</sup>/((*r*/*K*)<sup>*n*</sup> + 1)<br>*cei* = 0.584 · *grad_resp* · *sens* |
| **Split 20** | *c_safe* = max(1 · 10<sup>-9</sup>, *C*)<br>*rel_grad* = (*G*/*c_safe* if *C* > 0, else 0)<br>*grad_term* = *rel_grad*/(*rel_grad* + 3.05 · 10<sup>-3</sup>)<br>*conc_gate* = 0.223 · *c_safe*<sup>2</sup>/((0.472 · *c_safe* + 1)<sup>2</sup> · (2.19 · 10<sup>-9</sup> · *c_safe*<sup>2</sup> + 1))<br>*cei* = 0.707 · *conc_gate* · *grad_term* |
| **Split 21** | *Cs* = max(1 · 10<sup>-9</sup>, *C*)<br>*act* = *Cs*/((*Cs* + 6.72) · (*Cs*/2.38 · 10<sup>4</sup> + 1))<br>*cei* = 0.566 · *act* · tanh(321 · *G*/*Cs*) |
| **Split 22** | *C_safe* = max(1 · 10<sup>-12</sup>, *C*)<br>*act* = *C_safe*/(*C_safe* + 5.87)<br>*desens* = 1/(3.16 · 10<sup>-9</sup> · *C_safe*<sup>2</sup> + 1)<br>*steer* = tanh(325 · *G*/*C_safe*)<br>*cei* = 0.531 · *act* · *desens* · *steer* |
| **Split 23** | *rel_grad* = *G*/(*C* + 25.7)<br>*steer* = tanh(364 · *rel_grad*)<br>*inhibit* = 2.16 · 10<sup>4</sup>/(*C* + 2.16 · 10<sup>4</sup>)<br>*cei* = 0.53 · *inhibit* · *steer* |
| **Split 24** | *C_safe* = max(1 · 10<sup>-9</sup>, *C*)<br>*r* = *G*/*C_safe*<br>*grad_resp* = *r*/(\|*r*\| + 2.72 · 10<sup>-3</sup>)<br>*act* = (*C_safe*<sup>1.7</sup>)/(*C_safe*<sup>1.7</sup> + 14.9)<br>*desat* = 1/(3.76 · 10<sup>-8</sup> · *C_safe*<sup>1.7</sup> + 1)<br>*cei* = 0.663 · *act* · *desat* · *grad_resp* |
| **Split 25** | *C_s* = max(1 · 10<sup>-9</sup>, *C*)<br>*act* = (0.0164 · *C_s*<sup>2</sup>)/(0.0164 · *C_s*<sup>2</sup> + 1)<br>*des* = 1/(1.88 · 10<sup>-9</sup> · *C_s*<sup>2</sup> + 1)<br>*steer* = tanh(320 · *G*/*C_s*)<br>*cei* = 0.51 · *act* · *des* · *steer* |
| **Split 26** | *rel_grad* = (*G*/*C* if *C* > 1 · 10<sup>-6</sup>, else 0)<br>*act* = *C*<sup>2</sup>/(*C*<sup>2</sup> + 83.3)<br>*desens* = 1/(2.91 · 10<sup>-9</sup> · *C*<sup>2</sup> + 1)<br>*cei* = 0.471 · tanh(375 · *act* · *desens* · *rel_grad*) |
| **Split 27** | *c_safe* = max(1 · 10<sup>-6</sup>, *C*)<br>*lc* = log(*c_safe*)<br>*sens* = *e*<sup>-1.67·(0.164·*lc*-1)<sup>2</sup></sup><br>*rel_grad* = *G*/*c_safe*<br>*steer* = tanh(313 · *rel_grad*)<br>*cei* = 0.584 · *sens* · *steer* |
| **Split 28** | *C_safe* = max(1 · 10<sup>-9</sup>, *C*)<br>*rel_grad* = *G*/*C_safe*<br>*act* = *C_safe*/(*C_safe* + 4.43)<br>*inh* = 1/(2.69 · 10<sup>-9</sup> · *C_safe*<sup>2</sup> + 1)<br>*steer* = tanh(325 · *rel_grad*)<br>*cei* = 0.525 · *act* · *inh* · *steer* |
| **Split 29** | *C_safe* = max(1 · 10<sup>-9</sup>, *C*)<br>*r* = *G*/*C_safe*<br>*drive* = (0.559 · *r*<sup>1.46</sup>)/(*r*<sup>1.46</sup> + max (1 · 10<sup>-6</sup>, 1.7 · 10<sup>-3</sup>)<sup>1.46</sup>)<br>*sens* = *C_safe*<sup>1.46</sup> · max(1 · 10<sup>-6</sup>, 2.08 · 10<sup>4</sup>)<sup>1.46</sup>/((*C_safe*<sup>1.46</sup> + max (1 · 10<sup>-6</sup>, 5.26)<sup>1.46</sup>) · (*C_safe*<sup>1.46</sup> + max (1 · 10<sup>-6</sup>, 2.08 · 10<sup>4</sup>)<sup>1.46</sup>))<br>*cei* = *drive* · *sens* |

**S2 Table.** PySR equations for CEI. Final equation of one run of PySR on each of the 30 data splits. *C* in nM, *G* in nM/µm.

|  |  |
|---|---|
| **Split 0** | *G*/((2 · *G* + 0.0664)/1.36 + 4.2 · 10<sup>−3</sup> · (2.52 · 10<sup>−9</sup> · *C*<sup>3</sup> + *C* + 2 · *G*<sup>2</sup>)) |
| **Split 1** | tanh(*G*/(*G* + (3.52 · 10<sup>−12</sup> · *C*<sup>4</sup>/(*G* − 0.715) + *C* + *G* · (2 · *G* + 65.2) + 15.4)/242)) |
| **Split 2** | tanh(*G*/(*G* + (*C* + *G* · (*C*/34.6 + *G*) + 34.6)/230)) |
| **Split 3** | 2 · *G*/(2.86 · 10<sup>−9</sup> · *C*<sup>2</sup> · (*C*/(*G*/0.165 − 1.18) + 2 · *G* − 0.165) + 7.55 · 10<sup>−3</sup> · *C* + 3 · *G* + 0.165) |
| **Split 4** | 2.86 · *G*/(4 · *G* + (*C*<sup>2</sup>/1.52 · 10<sup>4</sup> + *C* + *G* · (2 · *G* − 0.491) + 21.1 + 1.31/(2 · *G* − 0.491))/97.2) |
| **Split 5** | tanh(*G*/(*G* + (*C* + *G* · (3 · *G* + 26.9) + (*C*<sup>2</sup>/187 − *C* · *G*)/74.5 + 22.1)/231)) |
| **Split 6** | *G*/(*G*/0.673 + 3.53 · 10<sup>−3</sup> · (7.39 · 10<sup>−5</sup> · *C* · (*C* + *G*<sup>2</sup> + 2 · *G*) + *C* + *G*<sup>2</sup>) + 0.0986) |
| **Split 7** | 190 · *G*/(*C* + 2 · *G* · (3.4 · 10<sup>−7</sup> · *C*<sup>2</sup> + *G*) − *G*/ − 4.33 · 10<sup>−3</sup> + 13.9) |
| **Split 8** | −0.528 · tanh(351 · *G*/(−0.0268 · *C* · *G* − *C* − 19)) |
| **Split 9** | tanh(*G*/(*G* + 4.33 · 10<sup>−3</sup> · (2.94 · 10<sup>−9</sup> · *C*<sup>3</sup> + *C* + 3 · *G*<sup>2</sup> + *G* + 2 · *G*/(*G* − 0.245)) + 0.0717)) |
| **Split 10** | 0.509 · tanh(*G*/(2.43 · 10<sup>−3</sup> · (5.7 · 10<sup>−5</sup> · *C* · (*C* − *G*) + *C* + *G*<sup>2</sup>) + 0.0901)) |
| **Split 11** | 315 · *G*/(*C* + *G* · (8.12 · 10<sup>−5</sup> · *C*<sup>2</sup> + *G*<sup>2</sup>)/(*G* − 0.244) + (*G* + 0.0568)/2.08 · 10<sup>−3</sup>) |
| **Split 12** | 0.477 · tanh(860 · *G*/(2 · *C* + *G*/(0.254 − *G*) + 43.2)) · tanh(−0.0232 + (1.32 · 10<sup>4</sup> · (*G*/(*C* + *G* − 0.0268) − 3.84 · 10<sup>−5</sup>))/(*G* + 4.76)) |
| **Split 13** | 2 · *G*/(3 · *G* + (*C*<sup>2</sup>/1.68 · 10<sup>4</sup> + *C* + 20.8)/129) |
| **Split 14** | tanh(271 · *G*/(2.43 · 10<sup>−5</sup> · *C* · (*C*<sup>2</sup> + 1.89 · 10<sup>−3</sup>)/(*G*/3.69 · 10<sup>−3</sup> − 5.8) + *C* + 2 · *G*<sup>2</sup> + *G*/2.86 · 10<sup>−3</sup> − 5/(*G* − 0.279))) |
| **Split 15** | tanh(*G*/(*G* + 4.03 · 10<sup>−3</sup> · (3.27 · 10<sup>−9</sup> · *C*<sup>3</sup> + *C* + 2 · *G* · (*G* + 18.8) + *G*/(*G* − 0.248)) + 0.0923)) |
| **Split 16** | *G*/(*G* + (3.85 · 10<sup>−5</sup> · *C* + 0.508) · (6.67 · 10<sup>−3</sup> · *C* + *G* + 0.149)) |
| **Split 17** | tanh(*G*/(*G* + (*G* + (*C*<sup>2</sup>/1.27 · 10<sup>4</sup> + *C* + 2 · *G*<sup>2</sup>)/16.1)/16.1 + 0.148)) |
| **Split 18** | tanh(*G*/(*G* + (*C*<sup>3</sup>/3.24 · 10<sup>8</sup> + *C* + 3 · *G* · (*G* + 22.1) + 22.1)/262)) |
| **Split 19** | 2 · *G*/(3 · *G* + *C* · (*C*/234 + *G*)/6230 + 0.0744 · (*C* + 19.3)/(*G* + 9.47)) |
| **Split 20** | −0.533 · tanh(1.37 · 10<sup>4</sup> · *C* · *G*/((*G* + 43.5) · (*C* · (−*C* + *G*) − 5 · *C* − 43.5))) |
| **Split 21** | tanh(2 · *G*/((2 · *G*/(*C* − 9.56 · 10<sup>−3</sup>) + 9.56 · 10<sup>−3</sup>) · (*C* + *G*<sup>2</sup>/(99.3 · *G*/(*C* + 5.33) − 0.0518) + *G* + 298 · *G*/(*C* · *G*<sup>3</sup> + 5.33) + *G*/(*G* − 9.56 · 10<sup>−3</sup>) + 0.0101))) |
| **Split 22** | tanh(77.4 · *G*/(*C* + *G*<sup>2</sup> + 2 · *G*/(3 · *G* − 0.727) − 0.716 · (*C* − 55.5/(*C* + 1.43))))/1.74 |
| **Split 23** | 0.546 · tanh((*G*<sup>2</sup> + *G*/3.1 · 10<sup>−3</sup>)/(*C* + *G* · (1.67 · 10<sup>−6</sup> · *C*<sup>2</sup> + 2 · *G*) + 20.7)) |
| **Split 24** | tanh(*G*/(*G* + 3.73 · 10<sup>−3</sup> · (3.21 · 10<sup>−9</sup> · *C*<sup>3</sup> + *C* + *G*<sup>2</sup>) + 0.0681))/1.14 |
| **Split 25** | tanh(*G* · (4 · 10<sup>−3</sup> · *C* − 328)/(−*C* + *C* · *G* · (0.124 · *G* + 0.293)/ − 366 − 3.84/(0.292 − *G*)))/1.86 |
| **Split 26** | tanh(*G*/(*G* + 3.5 · 10<sup>−3</sup> · (9.46 · 10<sup>−8</sup> · *C*<sup>3</sup>/(*G* − 0.229) + *C* + 5 · *G* · (*G* + 4 · *G*/(*G* − 0.229))) + 0.104)) |
| **Split 27** | 0.688 · *G*/(*G* + 2.76 · 10<sup>−3</sup> · (3.39 · 10<sup>−9</sup> · *C*<sup>3</sup> + *C* + 2 · *G*<sup>2</sup>) + 0.0627) |
| **Split 28** | tanh(*G*/(12 · *G*<sup>2</sup>/(*C* − 3 · *G* − 1.35) + *G* + 3.9 · 10<sup>−3</sup> · (4.7 · 10<sup>−3</sup> · *C* · (0.0152 · *C* + 2 · *G*/(0.252 − *G*)) + *C* + 2 · *G*<sup>2</sup>) + 0.072)) − 3.61 · 10<sup>−3</sup> |
| **Split 29** | 2 · *G*/(5.47 · 10<sup>−3</sup> · *C* + 3 · *G* + 7.13 · 10<sup>−7</sup> · (*C* · (*C* + *C*/(*G* − 0.237)) + 3 · *G*<sup>4</sup>) + 0.237) |

**S3 Table.** LLM equations for speed. As S1 Table, but for speed (µm/min).

|  |  |
|---|---|
| **Split 0** | *c_safe* = max(1 · 10<sup>−9</sup>, *C*)<br>*act* = (6.72 · *c_safe*<sup>2</sup>)/(*c_safe*<sup>2</sup> + 77.5)<br>*inh* = (−3.64 · *c_safe*)/(*c_safe* + 1000)<br>*grad* = −2.7 · 10<sup>−3</sup> · *G*<br>max(7.51, *act* + *grad* + *inh* + 12.1) |
| **Split 1** | *C_safe* = max(1 · 10<sup>−9</sup>, *C*)<br>*x* = log(*C_safe*/423)<br>*conc_bump* = *e*<sup>−0.0253·*x*<sup>2</sup></sup><br>*g_sat* = *G*/(*G* + 1)<br>*desens* = 1/(*C_safe*/4230 + 1)<br>*speed* = 8 · *conc_bump* − 4.74 · *desens* · *g_sat* + 11<br>max(7.5, *speed*) |
| **Split 2** | *c_safe* = max(1 · 10<sup>−9</sup>, *C*)<br>*log_c* = log(*c_safe*/8.89 + 1)<br>*conc_term* = (8.25 · *c_safe* · *e*<sup>−8.49·10<sup>−3</sup>·*log_c*<sup>2</sup></sup>)/(*c_safe* + 8.89)<br>*grad_term* = −1.71 · *G*/(*G* + 0.116)<br>max(7.5, *conc_term* + *grad_term* + 11.7) |
| **Split 3** | *Cs* = max(1 · 10<sup>−9</sup>, *C*)<br>*act* = 9.93 · *Cs*/(*Cs* + 11.6)<br>*grad* = −2.68 · \|*G*\|/(\|*G*\| + 0.0966)<br>*gate* = *e*<sup>−7.65·10<sup>−3</sup>·log (*Cs*)<sup>2</sup></sup><br>max(7.5, *gate* · (*act* + *grad*) + 11.8) |
| **Split 4** | *c* = max(0, *C*)<br>*g* = max(0, *G*)<br>*act* = 8.07 · *c*/(*c* + 9.39)<br>*inh* = 4.03 · *c*/(*c* + 742)<br>*grad_sens* = *c*/(*c* + 9.39)<br>max(7.5, *act* − *inh* − 0.0897 · $\sqrt{grad_sens \cdot g}$ + 11.5) |
| **Split 5** | *c* = max(0, *C*)<br>*g* = max(0, *G*)<br>*act* = *c*/(*c* + 6.19)<br>*inh* = (0.321 · *c*<sup>0.184</sup>)/(0.321 · *c*<sup>0.184</sup> + 1)<br>*grad* = *g*/(*g* + 1)<br>max(7.6, 12.7 · *act* − 1.36 · *grad* − 12.7 · *inh* + 12) |
| **Split 6** | *c* = max(0, *C*)<br>*g* = max(0, *G*)<br>*act* = *c*<sup>2</sup>/(*c*<sup>2</sup> + 53.3)<br>*inh* = *c*<sup>2</sup>/(*c*<sup>2</sup> + 1.41 · 10<sup>6</sup>)<br>*grad_sat* = *g*/(*g* + 100)<br>max(7.5, −3.02 · *act* · *grad_sat* + 6.13 · *act* − 2.27 · *inh* + 11.9) |
| **Split 7** | *c* = max(1 · 10<sup>−9</sup>, *C*)<br>*lc* = log(*c*)<br>*g* = \|*G*\|<br>*bump*1 = 3.37 · *e*<sup>(−111·(0.0949·*lc*−1)<sup>2</sup>)/11.8</sup><br>*bump*2 = 6.51 · *e*<sup>(−22.1·(0.213·*lc*−1)<sup>2</sup>)/10.4</sup><br>*grad* = −0.0525 · *g*/(*g* − 0.0525)<br>max(7.5, *bump*1 + *bump*2 + *grad* + 11.9) |
| **Split 8** | *c* = max(1 · 10<sup>−9</sup>, *C*)<br>*lc* = log(*c*)<br>*bell* = *e*<sup>−1.57·(0.106·*lc*−1)<sup>2</sup></sup><br>*inh* = *c*<sup>3</sup>/(*c*<sup>3</sup> + 3.11 · 10<sup>8</sup>)<br>*grad* = −2.12 · *G*/(*G* + 50)<br>max(7.5, *bell* · *grad* + 9.42 · *bell* − 4.69 · *inh* + 11.7) |
| **Split 9** | *lc* = log(max(1 · 10<sup>−9</sup>, *C*))<br>*bump* = *e*<sup>−1.25·(0.158·*lc*−1)<sup>2</sup></sup><br>*g_term* = (−0.369 · *G*<sup>2</sup>)/((*G* + 0.127)<sup>2</sup>)<br>max(7.5, 6.31 · *bump* · (*g_term* + 1) + 12.5) |
| **Split 10** | *c* = max(1 · 10<sup>−9</sup>, *C*)<br>*g* = max(0, *G*)<br>*act* = *c*/(*c* + 16.7)<br>*des* = 1/((*c*/99.7)<sup>0.194</sup> + 1)<br>*conc_effect* = *act* · *des*<br>*grad_boost* = (−0.905 · *conc_effect* · *g*)/(*g* + 1) + 1<br>max(7.5, 16.9 · *conc_effect* · *grad_boost* + 11.6) |
| **Split 11** | *c* = max(1 · 10<sup>−6</sup>, *C*)<br>*g* = max(1 · 10<sup>−6</sup>, *G*)<br>*occ* = *c*/(*c* + 1.17)<br>*v_c* = 11.7 · *occ*<sup>7.63</sup> · *e*<sup>− log(*c*)/8.78</sup> + 12.1<br>*snr* = *g*/√*c*<br>*grad_boost* = (−0.247 · *snr*)/(*snr* + 1) + 1<br>max(7.51, *grad_boost* · *v_c*) |
| **Split 12** | *c_safe* = max(1 · 10<sup>−9</sup>, *C*)<br>*act* = (*c_safe* · *e*<sup>− log(*c_safe*+1)/7.48</sup>)/(*c_safe* + 14.6)<br>*sens* = 1/(*c_safe*/14.6 + 1)<br>max(7.6, −9.29 · *G* · *sens* + 14.6 · *act* + 11.6) |
| **Split 13** | *Cs* = max(1 · 10<sup>−6</sup>, *C*)<br>*act* = *Cs*/(*Cs* + 10)<br>*inh* = log(*Cs*/15.1 + 1)<br>*grad* = −1.33 · \|*G*\|/(\|*G*\| + 1)<br>max(7.51, 8 · *act* + *grad* − 0.487 · *inh* + 11.9) |
| **Split 14** | *lc* = log(*C* + 1)<br>max(7.5, 10.7 · *C*/(*C* + 9.5) − 1.52 · *G*/(*G* + 0.139) − 0.596 · *lc* + 11.8) |
| **Split 15** | *c_safe* = max(1 · 10<sup>−9</sup>, *C*)<br>*base* = (46.5 · *c_safe*)/((*c_safe* + 26.6) · log(*c_safe* + 1)) + 10.9<br>*rel_grad* = *G*/*c_safe*<br>*grad* = −1.73 · tanh(214 · *rel_grad*)<br>max(7.5, *base* + *grad*) |
| **Split 16** | *act* = *C*/(*C* + 17.4)<br>*des* = 1/(0.323 · log(*C*/17.4 + 1) + 1)<br>*speed* = −8.47 · 10<sup>−3</sup> · *G* · *act* · *des* + 12.2 · *act* · *des* + 11.9<br>max(7.5, *speed*) |
| **Split 17** | *c_safe* = max(1 · 10<sup>−6</sup>, *C*)<br>*act* = (10.1 · *c_safe*)/(*c_safe* + 8.53)<br>*inh* = −0.618 · log(*c_safe* + 1)<br>*grad* = (−1 · 10<sup>9</sup> · *G*)/((*G* + 5.2 · 10<sup>8</sup>) · (*c_safe*/100 + 1))<br>max(7.6, *act* + *grad* + *inh* + 11.8) |
| **Split 18** | *lc* = log(max(0, *C*) + 1)<br>*act* = (0.0142 · *lc*<sup>4</sup>)/(0.0142 · *lc*<sup>4</sup> + 1)<br>*inh* = *e*<sup>−*lc*/7.56</sup><br>*grad* = −4.44 · *G*/(*G* + 0.0663)<br>max(7.5, *act* · *grad* · *inh* + 16.4 · *act* · *inh* + 11.9) |
| **Split 19** | *K* = max(1 · 10<sup>−9</sup>, 12.4)<br>*n* = max(0.5, 1.14)<br>*Kg* = max(1 · 10<sup>−9</sup>, 6000)<br>*occ* = *C* · (*C* + *K*)<sup>−*n*</sup><br>*unbound* = −*C*/(*C* + *K*) + 1<br>*grad_sat* = *G*/(*G* + *Kg*)<br>*speed* = −7.63 · 10<sup>4</sup> · *grad_sat* · *unbound* + 14.9 · *occ* + 11.9<br>max(7.5, *speed*) |
| **Split 20** | *Cs* = max(1 · 10<sup>−8</sup>, *C*)<br>*lc* = log(*Cs*)<br>*bell* = 49.5 · *e*<sup>−1.62·(0.0231·*lc*+1)<sup>2</sup></sup><br>*A* = *Cs*<sup>1.27</sup>/(*Cs*<sup>1.27</sup> + 18.7)<br>*grad* = −1.88 · *A* · *G*/(*G* + 50)<br>max(7.5, *A* · *bell* + *grad* + 11.6) |
| **Split 21** | *C* = max(0, *C*)<br>*act* = *C*/(*C* + 5.67)<br>*inh* = *C*/(*C* + 1330)<br>*conc_speed* = 7.94 · *act* − 3.97 · *inh* + 11.2<br>*grad_factor* = −4.4 · *G*/((*G* + 10) · (*C*/44.6 + 1)) + 1<br>*speed* = *conc_speed* · *grad_factor*<br>max(7.5, *speed*) |
| **Split 22** | *c_safe* = max(1 · 10<sup>−8</sup>, *C*)<br>*lc* = log(*c_safe*)<br>*act* = 7.08 · *e*<sup>(−24.9·(0.2·*lc*−1)<sup>2</sup>)/14.5</sup><br>*inh* = (−3.09 · *c_safe*)/(*c_safe* + 2250)<br>*grad* = −3.09 · *G*/((*G* + 1) · (*c_safe*/2250 + 1))<br>max(7.5, *act* + *grad* − *inh* + 11.5) |
| **Split 23** | *c_safe* = max(1 · 10<sup>−9</sup>, *C*)<br>*act* = *c_safe*/(*c_safe* + 43.3)<br>*desens* = 1/(log(*c_safe*/43.3 + 1) + 1)<br>*conc_term* = 24.4 · *act* · *desens*<br>*grad_term* = −6.29 · *G*/((*G* + 0.252) · $\sqrt{c_safe/43.3 + 1}$)<br>*speed* = *conc_term* + *grad_term* + 12.1<br>max(7.5, *speed*) |
| **Split 24** | *c* = max(1 · 10<sup>−9</sup>, *C*)<br>*g* = max(0, *G*)<br>*occ* = *c*/(*c* + 8.77)<br>*bell* = *e*<sup>−8.52·10<sup>−3</sup>·(log(*c*)−log(8.77))<sup>2</sup></sup><br>*grad_boost* = −1.35 · *g*/(*g* + 0.11)<br>max(7.5, 7.72 · *bell* · *occ* + *grad_boost* · *occ* + 11.9) |
| **Split 25** | *c* = max(1 · 10<sup>−9</sup>, *C*)<br>*g* = \|*G*\|<br>*act* = *c*/(*c* + 15.2)<br>*des* = 0.437 · *c*<sup>0.187</sup> + 1<br>*grad* = −15.9 · *g*/((*g* + 1) · (0.15 · log (*c*)<sup>2</sup> + 1))<br>max(7.51, 16.7 · *act*/*des* + *grad* + 11.7) |
| **Split 26** | *c_safe* = max(1 · 10<sup>−6</sup>, *C*)<br>*act* = (−4.67 · *c_safe*<sup>0.495</sup>)/(*c_safe*<sup>0.495</sup> + 26.2)<br>*inh* = (−7.34 · *c_safe*<sup>2</sup>)/(*c_safe*<sup>2</sup> + 76)<br>*grad* = −2.34 · \|*G*\|/(\|*G*\| + 133)<br>*speed* = *act* + *grad* − *inh* + 12.3<br>max(7.5, *speed*) |
| **Split 27** | *act* = 8.09 · *C*/(*C* + 11.6)<br>*inh* = 4.5 · *C*/(*C* + 624)<br>*grad* = −3.12 · *G*/(*G* + 183)<br>*speed* = *act* + *grad* − *inh* + 11.9<br>max(7.5, *speed*) |
| **Split 28** | *Cs* = max(1 · 10<sup>−9</sup>, *C*)<br>*act* = (0.0163 · *Cs*<sup>2</sup>)/(0.0163 · *Cs*<sup>2</sup> + 1)<br>*inh* = log(*Cs*/1.14 · 10<sup>4</sup> + 1)<br>*grad_term* = −1.9 · *G* · *act*/(*G* + 0.508)<br>max(7.5, 6.23 · *act* + *grad_term* − *inh* + 12.1) |
| **Split 29** | *c_term* = −4.47 · *C*/(*C* + 600) + 8.2 · *C*/(*C* + 12)<br>*g_term* = −0.101 · $\sqrt{\max(0, G)}$<br>max(7.5, *c_term* + *g_term* + 11.9) |

**S4 Table.** PySR equations for speed. As S2 Table, but for speed (µm/min).

|  |  |
|---|---|
| **Split 0** | 1.27 · (tanh((−4.22 · 10<sup>−3</sup> · *C* − *G*<sup>2</sup> + 16.4) · (2 · *C* − *G* − 14.8)) + tanh(*C* − 4.4 · 10<sup>−3</sup> · *G*<sup>3</sup> − 16.5) + 12) |
| **Split 1** | 12.2 + 35.8 · tanh(0.0332 · *C*)/ log(*C* + *G* · (*G* + 13.2) · (*G* + 123) + 2 · *G* + 13.2) |
| **Split 2** | log(*C* + (*C* · (*C* + *G*) + 31.3)/(*C* − 1.07 · 10<sup>7</sup> · *G* + 1.58)) − 1.59 · log(*C* + 118 · *G* + 1180/(*C* + 0.528)) + 21.3 |
| **Split 3** | − tanh(−*C* + *G*<sup>2</sup> + 9.11) + tanh(*C* − 2 · *G*<sup>3</sup> · (−*C*/(*G* − 9.18) + *G* · (*G* − 9.18) · (2 · *G* − (−*G*<sup>2</sup> − 2 · *G*))) + 2 · *G* − 9.11) + 15.1 |
| **Split 4** | (1.61 − tanh(*C* − *G*<sup>2</sup> − 580)) · tanh(*C* − *G* · (4 · *G*<sup>2</sup> + *G*) − 7.49) + 15.6 |
| **Split 5** | − tanh((*C* − 25.5) · (*C*/15.4 − 37.8)) + tanh(*C* − 5.49) + 15.7 |
| **Split 6** | *G*/(−*G* − 3.92) − tanh(−0.446 · (−*G* − (54.3 − 0.0763 · *C*)/(*G*<sup>2</sup> − 54.3) + 4.21)) + 16.7 + 24.6/(−*C* − 3.92) |
| **Split 7** | 2.55 · (tanh(*C* − 9.6) + 4.74 + *e*<sup>−0.441·(2.7·10<sup>−7</sup>·*C*<sup>2</sup>+*G*)</sup>) + tanh(*C* − *G*<sup>2</sup>) |
| **Split 8** | 15.2 + (*G*<sup>2</sup> + (*C* − (−4 · *C* + *G*))/(−*G* − 1.93) + 18.8 − (−2 · *C* + *G*)/(18.9 − 2 · *G*))/(−*C* − 5.5 + (−4 · *C* + *G*)/(37.1 − *C*)) |
| **Split 9** | 5.21 · (tanh(0.0684 · *C*) + 2.04) − tanh(0.0923 · *C* − 62.9) + tanh(0.0923 · *C* − *G*<sup>2</sup>) |
| **Split 10** | 1.7 · (2 · *C* + (14.8 · *C* + 16.4 · *C*/(*G* · (*C* + 14.9)/1.84 + 1.2))/(*C*/176 + 7.03))/(*C* + *G*<sup>2</sup> + 14.9) + 11.7 |
| **Split 11** | −*G*/830 + tanh(*C*) + tanh((16.4 − *C*)/(*G* − 10.7)) − tanh(739/(16.4 − 2 · *C*)) + 14.6 |
| **Split 12** | (−*e*<sup>*C*/−11.4</sup>)/0.147 − tanh(*G* − 15.8) − tanh(*C*/16.3 + *G* − 33.5) + 16.3 |
| **Split 13** | tanh(*C*) + tanh((11.8 − *C*)/(*G* − 11.8)) + tanh(*C* + *C*/(*G* − 5.03) − *G*<sup>2</sup> − 5.03) + 14.1 |
| **Split 14** | (3.67 − 2.89 · tanh((*G* − (*G* − 12.7) · (*G* + 104))/(−*C* − 104 · (3 · *G* − (*C*/0.11 + 104)/(15.7 − 2 · *C*))))) · tanh(*C*) + 11.8 |
| **Split 15** | (*e*<sup>0.729−3.78·10<sup>−4</sup>·*C*</sup> − 3.47 · *e*<sup>−0.0513·*C*</sup>) · (*e*<sup>−14.5·(*G*−0.0292)</sup> + *e*<sup>−0.109·*G*</sup>) + *e*<sup>0.0487−0.0109·*G*</sup> + 14.4 |
| **Split 16** | − tanh(−*C* · (−1.91 · 10<sup>−3</sup> · *C*<sup>2</sup> + *C*) + *G*/1.34 · 10<sup>−4</sup> + 15.8) − tanh(1.34 · 10<sup>−4</sup> · *C*<sup>2</sup> + *G*<sup>3</sup> − *G* + 15.8 · (15.8 − *C*)) + 16.1 |
| **Split 17** | tanh((523 − *C*) · (*C* − (−*C* + *G*) − 12.5)) − tanh(−*C* + 11.9 · *G*<sup>2</sup> + 12.5) − tanh(−*C*<sup>2</sup> + *G* · (*C* · *G* + 1.66 · 10<sup>4</sup>) + 11.9) + 15.2 |
| **Split 18** | 15.4 + (tanh(*C* − 7.25) − tanh(3.53 · 10<sup>−4</sup> · *C*<sup>2</sup> − *C* + 15.6))/(*G* + 0.619) |
| **Split 19** | tanh(2.99 · (*C* − 9.97) · (*G* − 9.65) · (*G* + 44.2)/((*C* − 5.29) · (*C*/0.548 − 9.64)))/ − 0.39 + 15.6 |
| **Split 20** | −7.04 · *e*<sup>−0.0869·*C*+*G*·(−*C*+*G*)·(*G*−0.524)</sup> + *e*<sup>0.659·*C*−*G*+0.66·(−*C*+*G*+1.92)</sup> + 15.2 |
| **Split 21** | −3.13 · 10<sup>−3</sup> · *G* + tanh(*C*) + 14.7 + tanh(*C* − 8.27)/(−2.88 · 10<sup>−4</sup> · *C* + *G* + 0.37) |
| **Split 22** | −*C*/(*C* − 8.25 · *C*/11.1 + 6.46 · *G*<sup>2</sup> + *G* + 188) − (8.03 − 6.49 · *C*)/(*C* + 8.02 · *G*<sup>2</sup> + 8.03) + 12.9 |
| **Split 23** | log(3260 − 3 · *G*) + tanh(*C*) − tanh(2 · *G*) + tanh(*C* · (2460 − *C*)) + tanh(*C* − 15.3) + tanh(*C* − 8.81) + 6.07 |
| **Split 24** | *G* − (*G* + tanh(*G*)) + tanh(*G* · (*C* − *G*<sup>2</sup>)) + tanh(2 · *C* − 19.4) + tanh(2 · *C* − *G*<sup>4</sup> + *G* − 13.3) + 14.8 |
| **Split 25** | (*C*/(*C* + *G*<sup>2</sup> − (*C* − 13.5)/(*G* + −*C* · (*G* − 0.4)/ − 223 + 2.78)) + 2.65)/0.23 |
| **Split 26** | − log(*G* + 7.58) + tanh(*C* − 9.86) + tanh(*C* − 6.05) + 17.1 |
| **Split 27** | 3.54 · (tanh(0.127 · (*C* − 6.15)) − 13.7/(−*G* − 28.5)) − tanh(1.68 · 10<sup>−3</sup> · *C* − 3.07) + 11.7 |
| **Split 28** | (tanh(0.0751 · *C*))/0.18 − tanh(2 · *C* · (*C*/(*C* − 511) + *G*)) − tanh(*G* − 511) − tanh(2 · *G* − 23.4) + 10.1 |
| **Split 29** | (4 · *C* − *G* · (*C* + 1600)/24.6 − 22.5)/(*C*<sup>2</sup>/1600 + *C* + 7.26) + 14.9 |

### S1 Text: Prompts

Prompts are given exactly as sent to the model. Each prompt is a system message and a user message. The user message has a fixed part (problem, inputs, target, scoring and rules), followed by up to three earlier equations drawn from the population with their scores and fitted constants, a table comparing the best of these with the training data, and the request. Shown is the first prompt of split 0, in which the only earlier equation is the seed; later prompts differ only in the equations and the table.

#### A. System message (all searches)

You propose compact, mechanistically interpretable mathematical models and write them as short vectorised NumPy functions. Reply with a one- or two-line idea, then exactly one ```python code block. No other text.

#### B. Standard prompt for CEI (split 0, first iteration)

We are modelling how single Dicty cells steer during chemotaxis towards a non-hydrolysable cAMP analogue. Cells migrate across a 1 mm bridge that carries a stable, linear, one-dimensional gradient along +x. The data are from the middle 900 micrometres of the bridge.

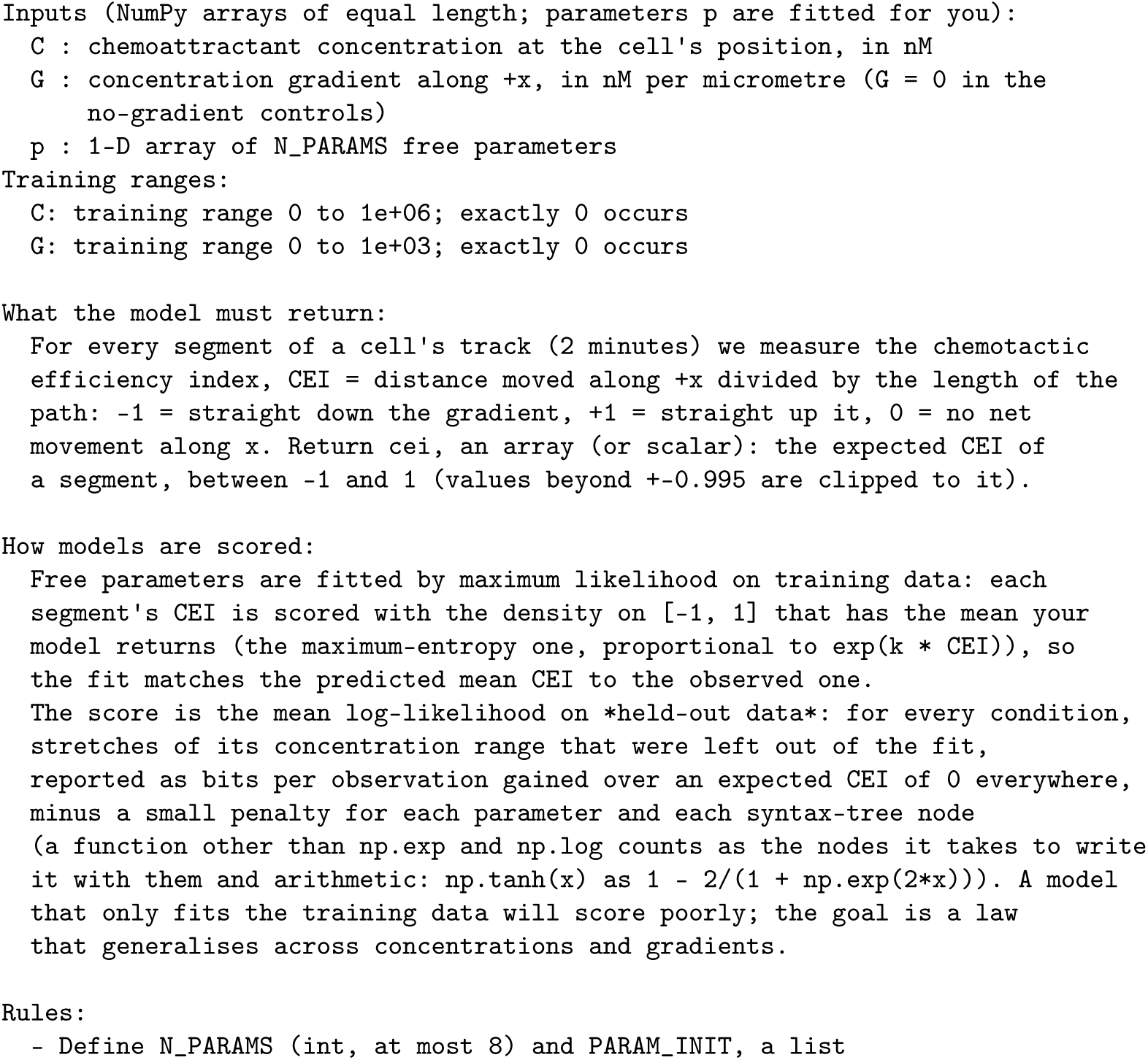
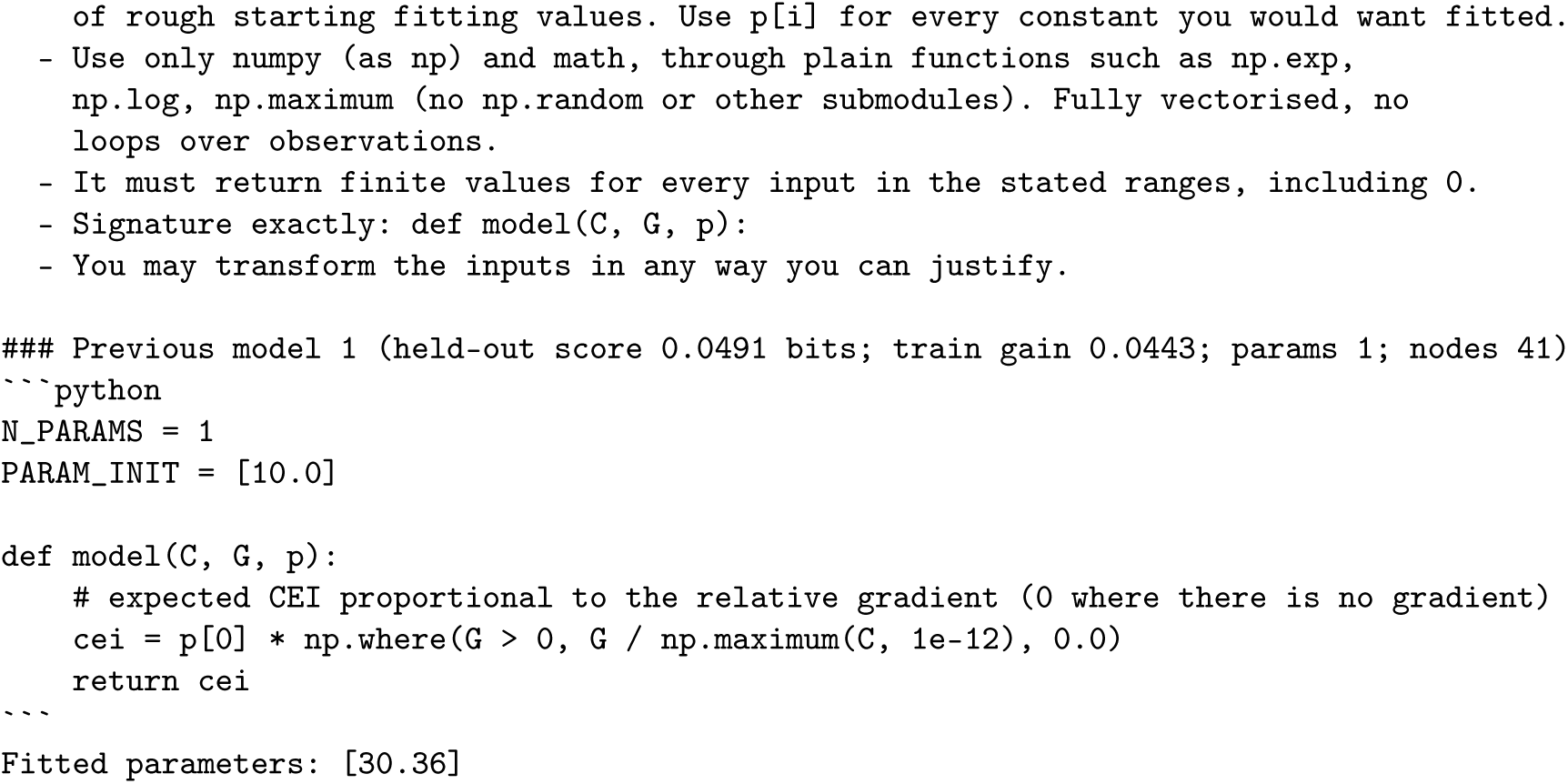

Check of the best model above on the *training* data, each gradient condition in concentration bins (mean CEI observed vs predicted; positive = net movement towards +x):

| C | G | n | obs | pred |
|---|---|---|---|---|
| 0 | 0 | 5 | -0.001 | +0.000 |
| 10 | 0 | 4 | +0.006 | +0.000 |
| 2.5..8.5 | 0.01 | 5 | +0.069 | +0.062 |
| 50 | 0 | 5 | -0.009 | +0.000 |
| 7.5..47.5 | 0.05 | 6 | +0.255 | +0.090 |
| 15..85 | 0.1 | 6 | +0.294 | +0.075 |
| 102.5..147.5 | 0.05 | 5 | +0.063 | +0.012 |
| 105..195 | 0.1 | 5 | +0.171 | +0.024 |
| 37.5..237.5 | 0.25 | 5 | +0.218 | +0.102 |
| 215..295 | 0.1 | 4 | +0.058 | +0.012 |
| 500 | 0 | 5 | -0.013 | +0.000 |
| 262.5..487.5 | 0.25 | 6 | +0.068 | +0.022 |
| 175..475 | 0.5 | 5 | +0.213 | +0.048 |
| 612.5..737.5 | 0.25 | 5 | +0.039 | +0.011 |
| 575..925 | 0.5 | 5 | +0.118 | +0.021 |
| 50..850 | 1 | 6 | +0.372 | +0.153 |
| 1075..1425 | 0.5 | 5 | +0.102 | +0.012 |
| 550..1150 | 1 | 5 | +0.250 | +0.041 |
| 225..1425 | 1.5 | 5 | +0.318 | +0.086 |
| 1750..2350 | 1 | 5 | +0.051 | +0.015 |
| 875..2375 | 2.5 | 5 | +0.189 | +0.050 |
| 1725..2775 | 1.5 | 4 | +0.100 | +0.021 |
| 5000 | 0 | 6 | -0.009 | +0.000 |
| 2625..4875 | 2.5 | 4 | +0.121 | +0.020 |
| 250..4750 | 5 | 5 | +0.300 | +0.158 |
| 5375..6375 | 2.5 | 4 | +0.036 | +0.013 |
| 1e+04 | 0 | 5 | +0.003 | +0.000 |
| 5250..8250 | 5 | 5 | +0.113 | +0.023 |
| 500..6500 | 10 | 5 | +0.423 | +0.202 |
| 750..9750 | 15 | 4 | +0.393 | +0.199 |
| 1.15e+04..1.85e+04 | 10 | 4 | +0.085 | +0.021 |
| 3750..2.125e+04 | 25 | 6 | +0.232 | +0.081 |
| 7500..2.55e+04 | 30 | 5 | +0.198 | +0.062 |
| 2.625e+04..4.625e+04 | 25 | 6 | +0.040 | +0.022 |
| 2500..4.75e+04 | 50 | 5 | +0.187 | +0.184 |
| 1e+05 | 0 | 6 | +0.016 | +0.000 |
| 5.75e+04..9.75e+04 | 50 | 6 | +0.007 | +0.021 |
| 1.5e+04..9.5e+04 | 100 | 5 | +0.114 | +0.093 |
| 1e+06 | 0 | 5 | -0.009 | +0.000 |
| 5e+04..7.5e+05 | 1000 | 5 | +0.041 | +0.182 |

Propose ONE new model that you expect to score higher than all of the above. Prefer changing the functional form or the mechanism over re-tuning constants, and keep it as simple as the data allow. One- or two-line idea, then the code.

#### C. Standard prompt for speed (split 0, first iteration)

We are modelling how fast single Dicty cells move during chemotaxis towards a non-hydrolysable cAMP analogue. Cells migrate across a 1 mm bridge that carries a stable, linear, one-dimensional gradient along +x. The data are from the middle 900 micrometres of the bridge.

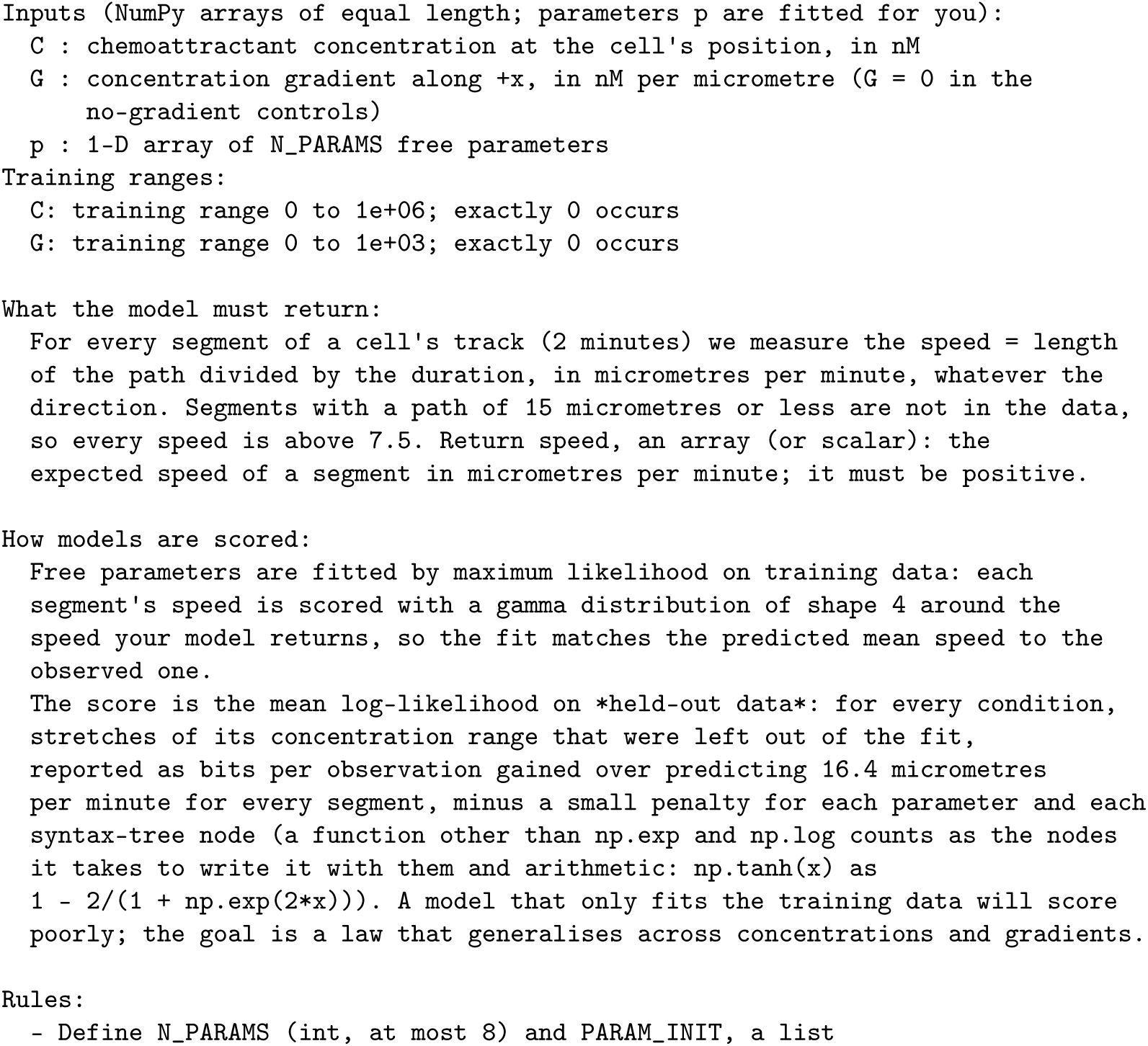
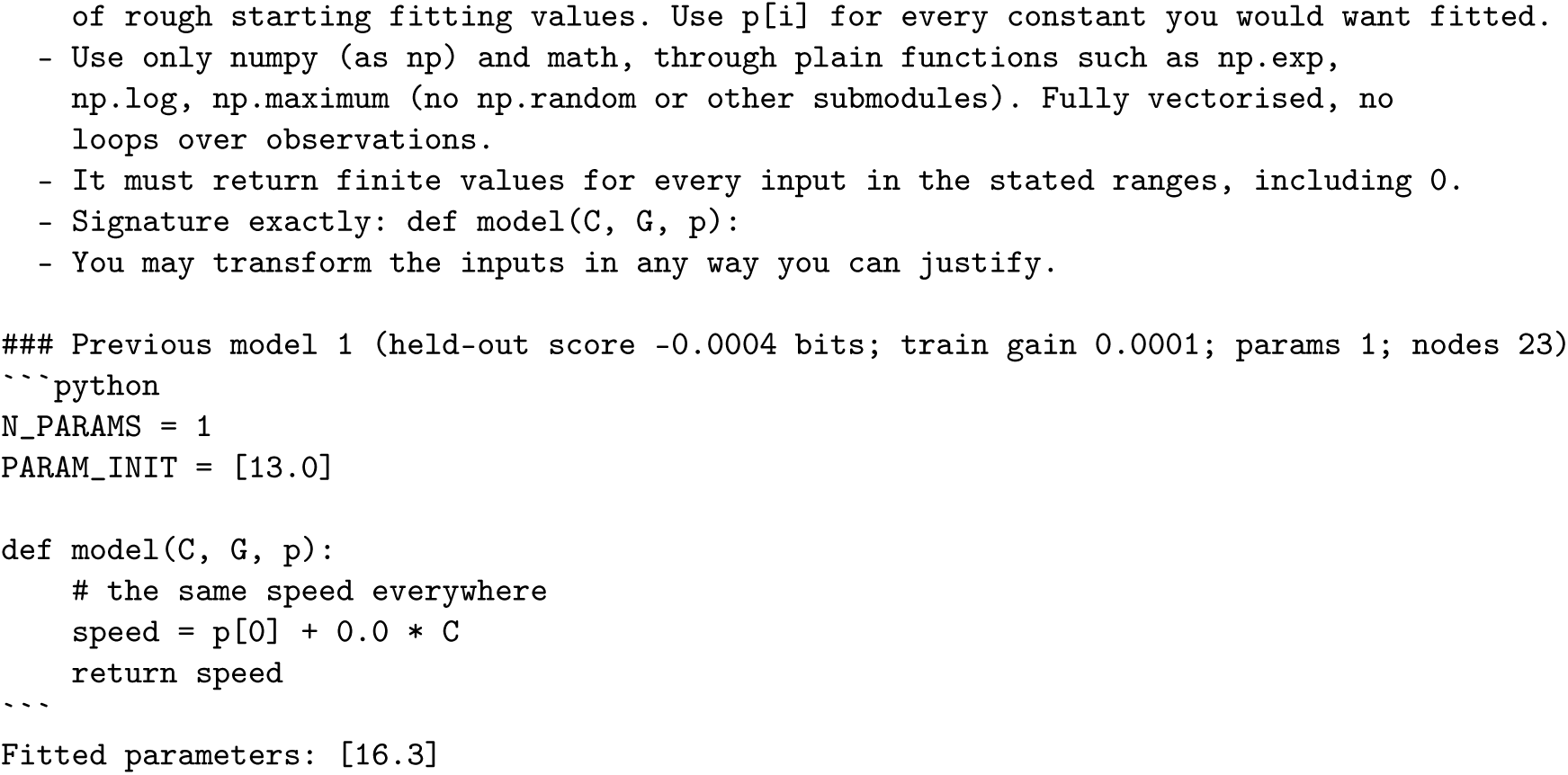

Check of the best model above on the *training* data, each gradient condition in concentration bins (mean speed (um/min) observed vs predicted):

| C | G | n | obs | pred |
|---|---|---|---|---|
| 0 | 0 | 5 | 12.14 | 16.30 |
| 10 | 0 | 4 | 16.80 | 16.30 |
| 2.5..8.5 | 0.01 | 5 | 13.56 | 16.30 |
| 50 | 0 | 5 | 18.61 | 16.30 |
| 7.5..47.5 | 0.05 | 6 | 18.45 | 16.30 |
| 15..85 | 0.1 | 6 | 17.19 | 16.30 |
| 102.5..147.5 | 0.05 | 5 | 19.21 | 16.30 |
| 105..195 | 0.1 | 5 | 17.22 | 16.30 |
| 37.5..237.5 | 0.25 | 5 | 16.62 | 16.30 |
| 215..295 | 0.1 | 4 | 18.84 | 16.30 |
| 500 | 0 | 5 | 21.12 | 16.30 |
| 262.5..487.5 | 0.25 | 6 | 18.90 | 16.30 |
| 175..475 | 0.5 | 5 | 19.37 | 16.30 |
| 612.5..737.5 | 0.25 | 5 | 15.45 | 16.30 |
| 575..925 | 0.5 | 5 | 17.24 | 16.30 |
| 50..850 | 1 | 6 | 17.24 | 16.30 |
| 1075..1425 | 0.5 | 5 | 16.59 | 16.30 |
| 550..1150 | 1 | 5 | 15.05 | 16.30 |
| 225..1425 | 1.5 | 5 | 17.15 | 16.30 |
| 1750..2350 | 1 | 5 | 16.47 | 16.30 |
| 875..2375 | 2.5 | 5 | 18.21 | 16.30 |
| 1725..2775 | 1.5 | 4 | 17.15 | 16.30 |
| 5000 | 0 | 6 | 15.77 | 16.30 |
| 2625..4875 | 2.5 | 4 | 14.84 | 16.30 |
| 250..4750 | 5 | 5 | 16.09 | 16.30 |
| 5375..6375 | 2.5 | 4 | 15.82 | 16.30 |
| 1e+04 | 0 | 5 | 15.62 | 16.30 |
| 5250..8250 | 5 | 5 | 13.99 | 16.30 |
| 500..6500 | 10 | 5 | 16.30 | 16.30 |
| 750..9750 | 15 | 4 | 14.89 | 16.30 |
| 1.15e+04..1.85e+04 | 10 | 4 | 18.21 | 16.30 |
| 3750..2.125e+04 | 25 | 6 | 15.46 | 16.30 |
| 7500..2.55e+04 | 30 | 5 | 15.67 | 16.30 |
| 2.625e+04..4.625e+04 | 25 | 6 | 13.84 | 16.30 |
| 2500..4.75e+04 | 50 | 5 | 14.90 | 16.30 |
| 1e+05 | 0 | 6 | 16.45 | 16.30 |
| 5.75e+04..9.75e+04 | 50 | 6 | 15.49 | 16.30 |
| 1.5e+04..9.5e+04 | 100 | 5 | 13.96 | 16.30 |
| 1e+06 | 0 | 5 | 13.73 | 16.30 |
| 5e+04..7.5e+05 | 1000 | 5 | 12.57 | 16.30 |

Propose ONE new model that you expect to score higher than all of the above. Prefer changing the functional form or the mechanism over re-tuning constants, and keep it as simple as the data allow. One- or two-line idea, then the code.

#### D. Prompt variants for CEI (Fig. 5)

No biology, parameters described:

We are modelling how objects steer while moving towards an attractive source. There is a stable, linear, one-dimensional gradient along +x.

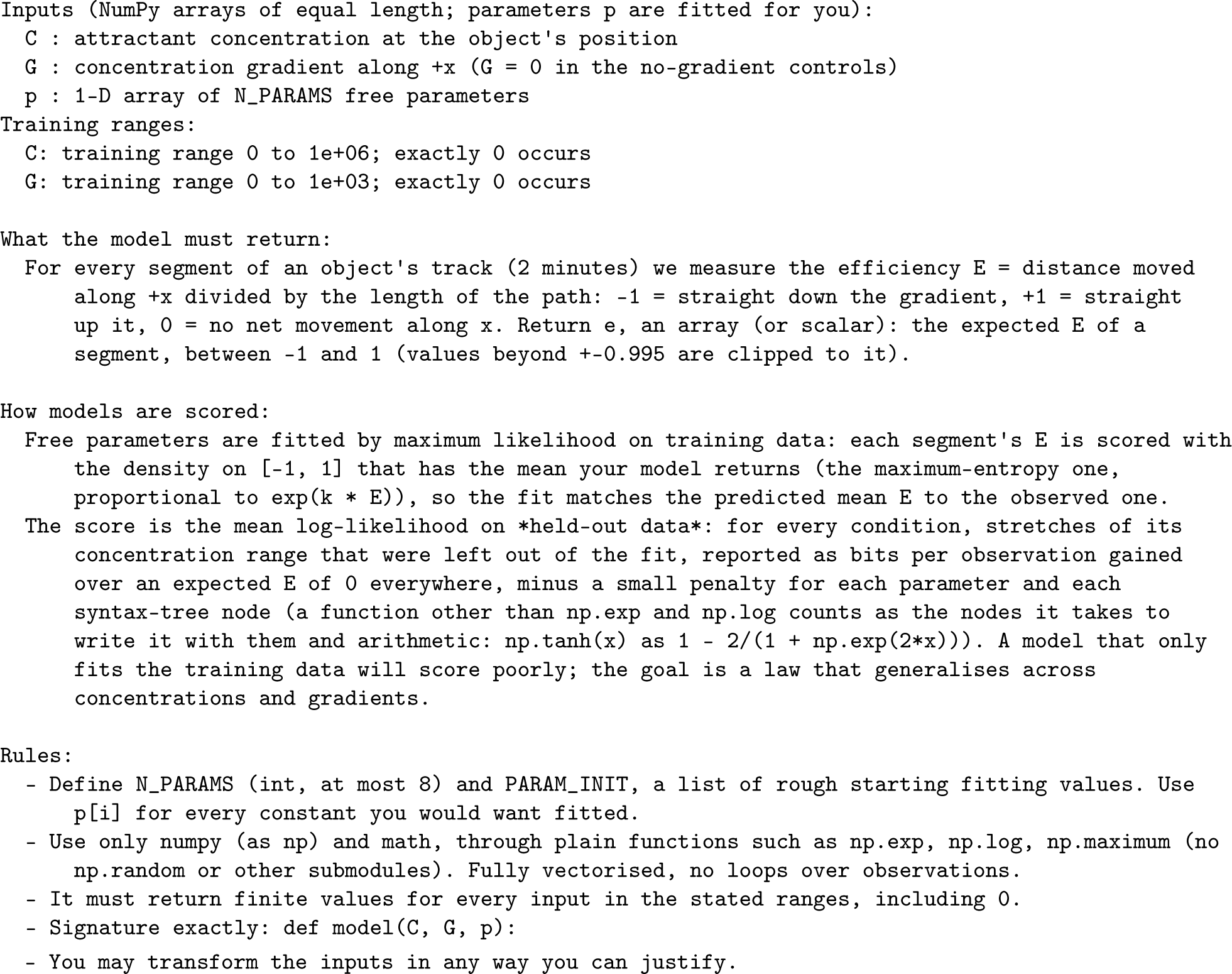

No biology, parameters undescribed:

We are modelling how objects are determined.

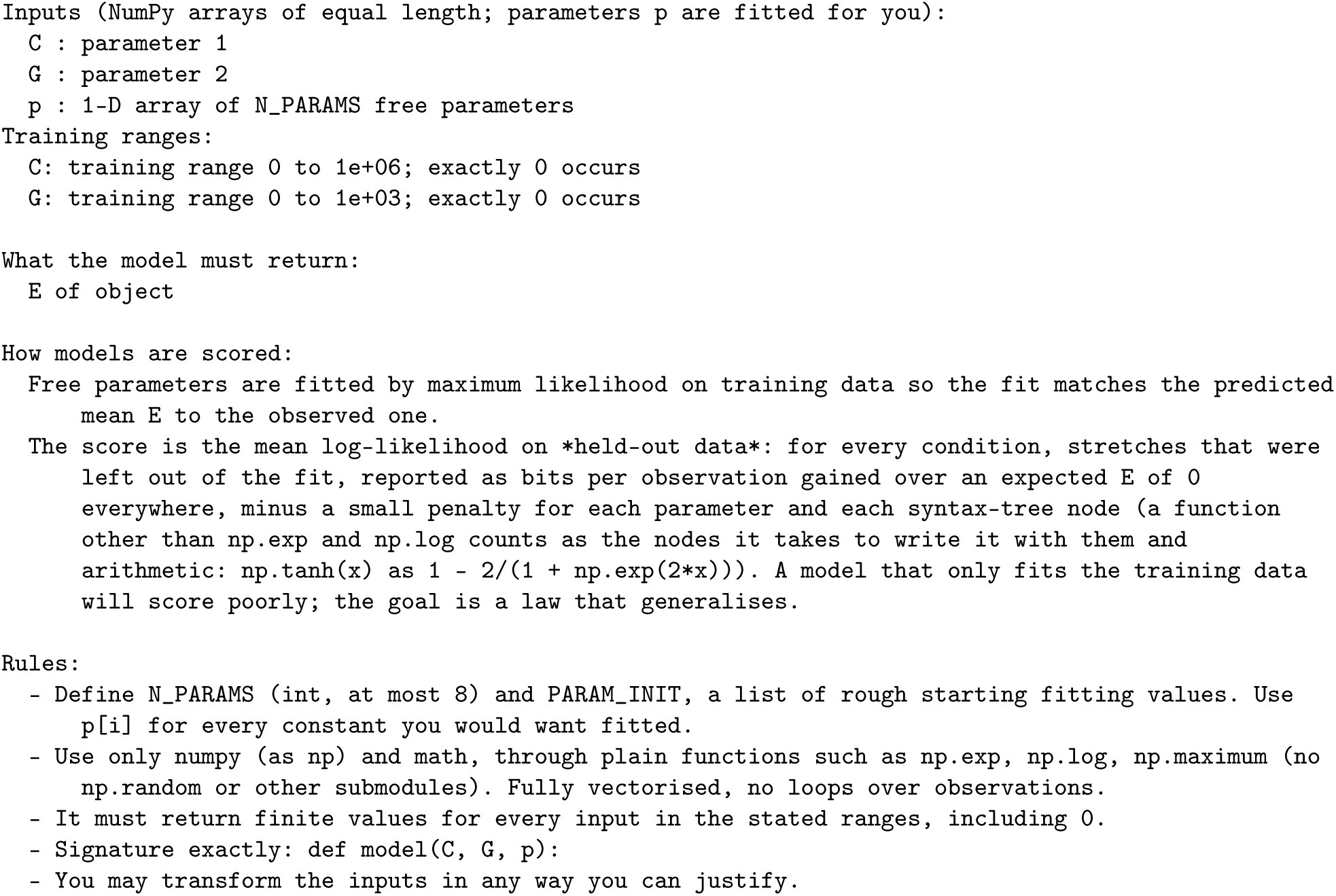

***Dictyostelium* named, parameters undescribed:**

We are modelling how Dictyostelium cells are determined.

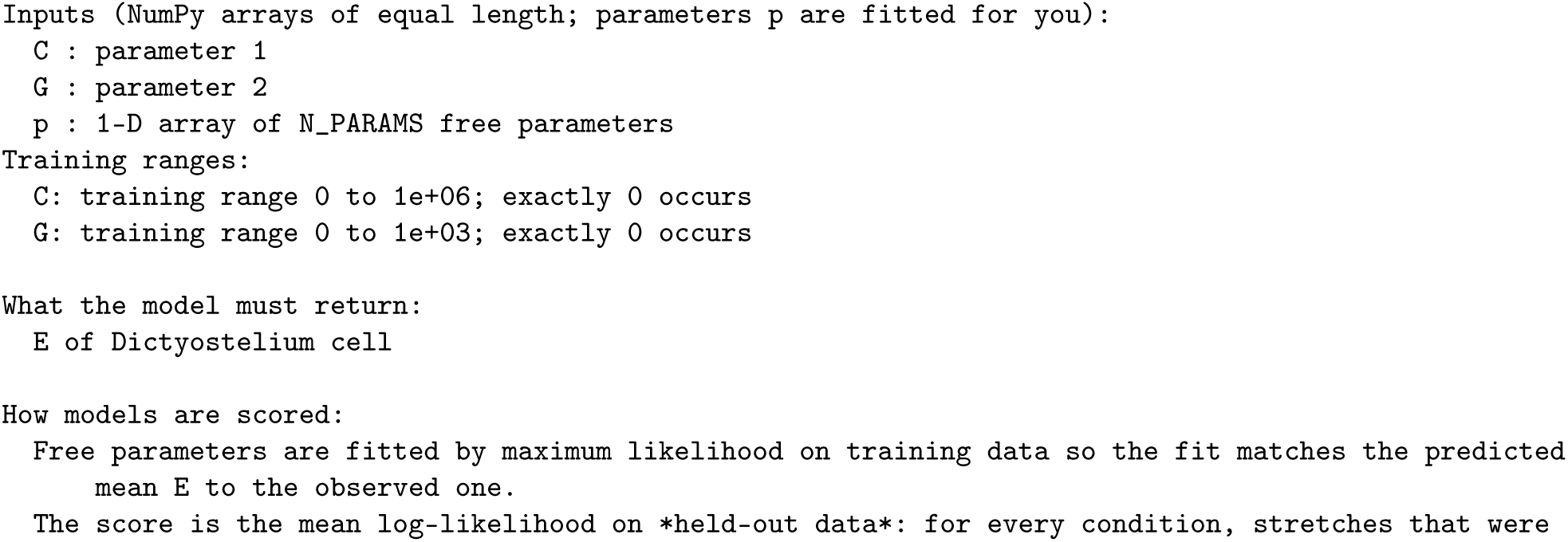
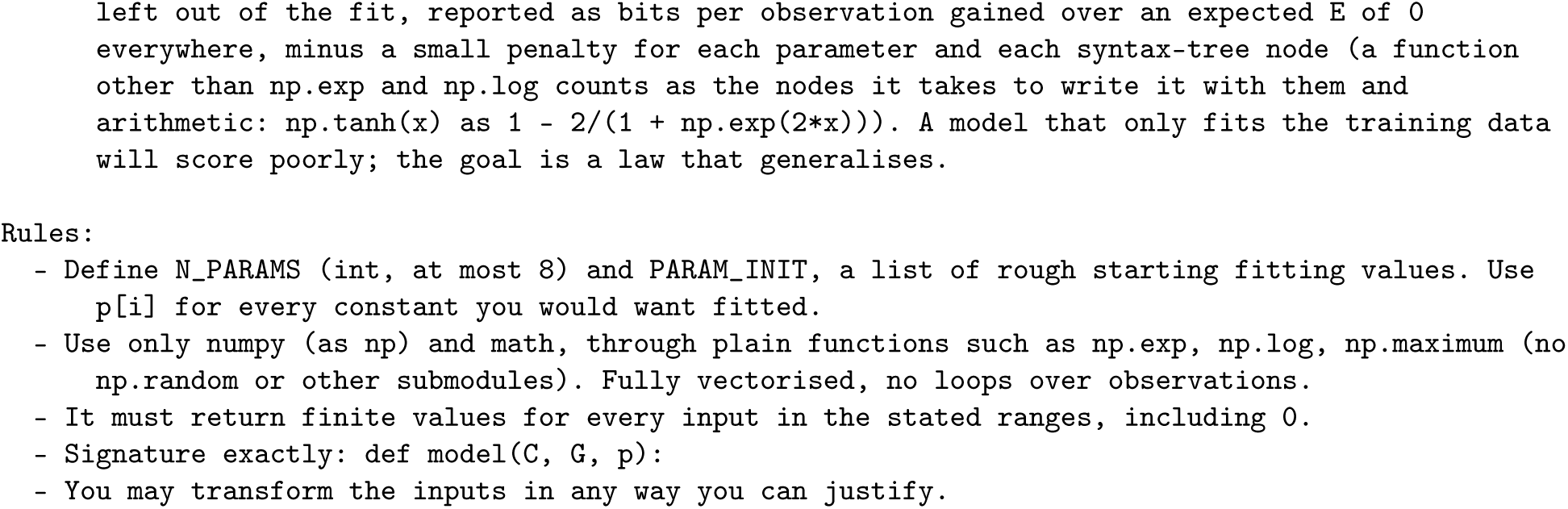

#### E. Seed equations

The seed is the first earlier equation shown to the model (“Previous model 1” in B and C).

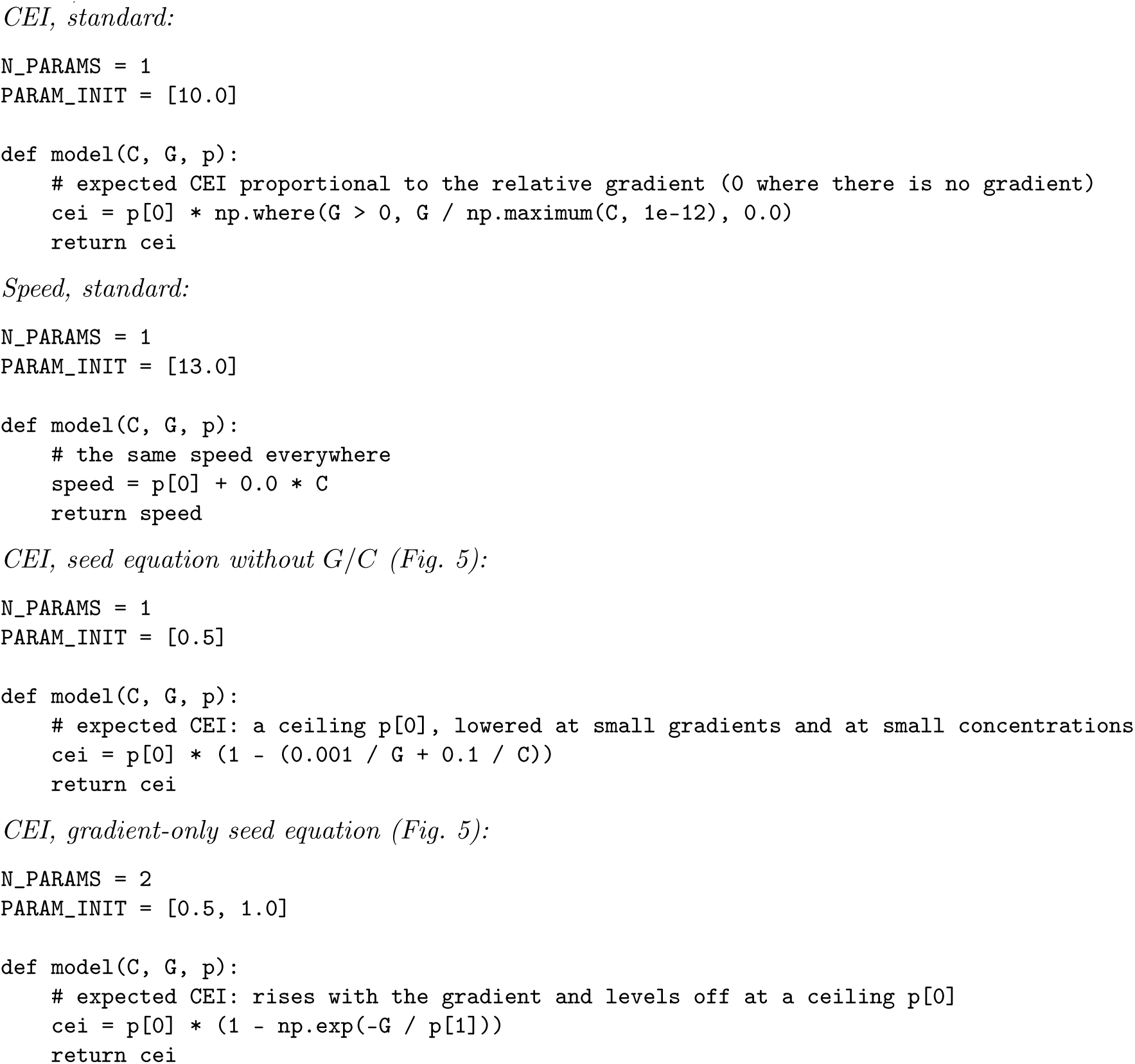

### S2 Text Function costs

Every syntax-tree node costs 10*^−^*^5^ bits and every fitted constant 10*^−^*^4^ bits (penalty ×1). np.exp, np.log and arithmetic cost their nodes. Each use of a function below adds the listed number of nodes: the nodes needed to write it with exp, log and arithmetic (e.g. tanh *x* = 1 − 2*/*(1 + *e*^2*x*^)). Functions with no such expansion (trigonometric and special functions) add 14. All other NumPy functions (e.g. np.maximum, np.where, np.sqrt, np.power) cost only their nodes.

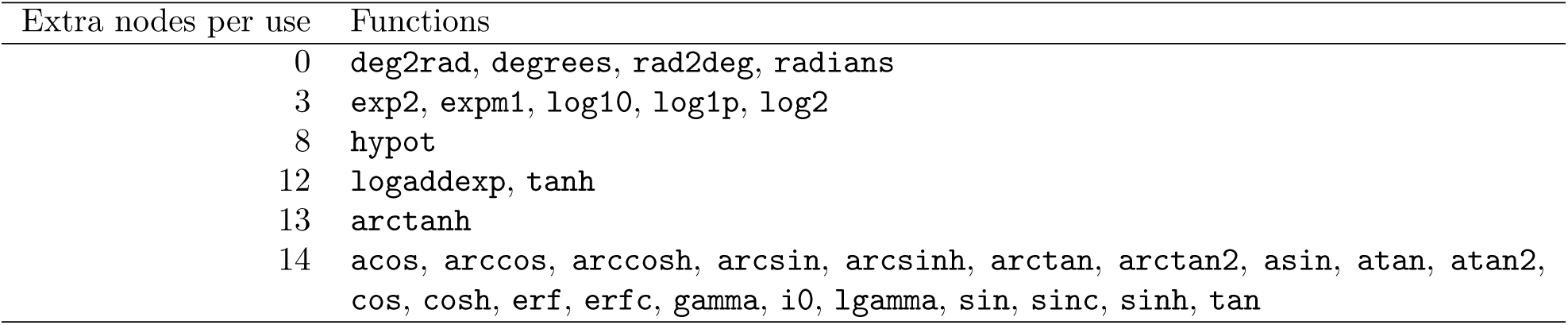

