## Supplemental file 1 for "Understanding chemotaxis through AI-guided equation discovery from quantitative experimental data": S1_llm_cei.py

````
"""S1 Table as Python: LLM equations for CEI.

split_<r>(C, G) gives the predicted CEI of split r (30 splits: 0-29); C is the concentration in nM, G the
gradient in nM/um, both NumPy arrays (or numbers). Each function holds the program exactly as it was written,
called with its fitted constants p.
The search scored every prediction clipped to [-0.995, 0.995]; clip() below does the same.

Above each split_<r>() is the LLM's raw reply that proposed it, as a comment; RAW_REPLIES at the end
holds the same replies as strings (None for a seed program).
"""
import math

import numpy as np


# Split 0: the LLM's raw reply (iteration 28, prompt 7, 351 tokens, finish: stop); the equation below is its code block.
#   The data shows a non-monotonic, "bell-shaped" response to absolute concentration C (peaking around 10^3-10^4 nM) that is independent of the relative gradient G/C at high concentrations, suggesting the steering efficiency depends on the absolute receptor occupancy or signal strength rather than just the fractional change. I model this as a saturating activation term multiplied by a desensitization term, both acting on C, and multiply by the tanh of the relative gradient for directionality.
#
#   ```python
#   N_PARAMS = 4
#   PARAM_INIT = [0.5, 100.0, 1e4, 10.0]
#
#   def model(C, G, p):
#       max_cei, k_act, k_inh, k_grad = p
#
#       C_safe = np.maximum(C, 1e-9)
#
#       # Relative gradient signal
#       rel_g = G / C_safe
#
#       # Saturating steering response to relative gradient
#       steer = np.tanh(k_grad * rel_g)
#
#       # Biphasic concentration dependence:
#       # Activation: Hill function n=2 (onset)
#       act = (C_safe ** 2) / ((C_safe ** 2) + (k_act ** 2))
#
#       # Desensitization: Reciprocal decay (high C cutoff)
#       inh = 1.0 / (1.0 + C_safe / k_inh)
#
#       cei = max_cei * steer * act * inh
#
#       return np.clip(cei, -0.995, 0.995)
#   ```
def split_0(C, G):
    """Split 0: the LLM's final equation, its code as written, with the constants fitted on this split's training bins."""
    p = np.array([0.5232414083748957, 7.687409894326362, 26988.267867511095, 330.7845484358907])

    def model(C, G, p):
        max_cei, k_act, k_inh, k_grad = p
    
        C_safe = np.maximum(C, 1e-9)
    
        # Relative gradient signal
        rel_g = G / C_safe
    
        # Saturating steering response to relative gradient
        steer = np.tanh(k_grad * rel_g)
    
        # Biphasic concentration dependence:
        # Activation: Hill function n=2 (onset)
        act = (C_safe ** 2) / ((C_safe ** 2) + (k_act ** 2))
    
        # Desensitization: Reciprocal decay (high C cutoff)
        inh = 1.0 / (1.0 + C_safe / k_inh)
    
        cei = max_cei * steer * act * inh
    
        return np.clip(cei, -0.995, 0.995)

    return model(C, G, p)


# Split 1: the LLM's raw reply (iteration 11, prompt 4, 319 tokens, finish: stop); the equation below is its code block.
#   The data shows that chemotactic efficiency (CEI) is driven by the *relative* gradient (G/C), which saturates, and that the cell's sensitivity to this signal depends on absolute concentration: it rises at low C (activation) but desensitizes at very high C (receptor saturation/adaptation). A simple mechanistic model uses a Hill function for activation and a hyperbolic term for desensitization, multiplied by the saturated relative gradient response.
#
#   ```python
#   N_PARAMS = 5
#   PARAM_INIT = [0.8, 10.0, 2.0, 1e4, 0.01]
#
#   def model(C, G, p):
#       C_safe = np.maximum(C, 1e-6)
#       # Relative gradient sensing with saturation
#       rel_grad = G / C_safe
#       grad_resp = rel_grad / (rel_grad + p[4])
#
#       # Concentration-dependent sensitivity:
#       # Activation: Hill function rising from 0
#       act = (C_safe / p[1])**p[2]
#       # Desensitization: Hyperbolic decay at high C
#       desat = p[3] / (C_safe + p[3])
#
#       sens = act / (act + 1) * desat
#
#       cei = p[0] * grad_resp * sens
#       return np.clip(cei, -0.995, 0.995)
#   ```
def split_1(C, G):
    """Split 1: the LLM's final equation, its code as written, with the constants fitted on this split's training bins."""
    p = np.array([0.7069423631481482, 5.748610244706734, 0.7674835776848155, 21733.03694518932, 0.0027359340644986276])

    def model(C, G, p):
        C_safe = np.maximum(C, 1e-6)
        # Relative gradient sensing with saturation
        rel_grad = G / C_safe
        grad_resp = rel_grad / (rel_grad + p[4])
    
        # Concentration-dependent sensitivity:
        # Activation: Hill function rising from 0
        act = (C_safe / p[1])**p[2]
        # Desensitization: Hyperbolic decay at high C
        desat = p[3] / (C_safe + p[3])
    
        sens = act / (act + 1) * desat
    
        cei = p[0] * grad_resp * sens
        return np.clip(cei, -0.995, 0.995)

    return model(C, G, p)


# Split 2: the LLM's raw reply (iteration 27, prompt 3, 295 tokens, finish: stop); the equation below is its code block.
#   The data shows that the peak chemotactic efficiency (CEI) shifts to higher concentrations as the gradient steepens, which a simple relative gradient $G/C$ fails to capture. I model this with an absolute-sensitivity term $\exp(-C/K_{sat})$ that scales down at high C, combined with a saturating activation term $C/(C+K_{act})$, and a steering signal based on the relative gradient $G/(C+K)$, allowing the optimal concentration to rise with G.
#
#   ```python
#   import numpy as np
#
#   N_PARAMS = 4
#   PARAM_INIT = [100.0, 100.0, 1e4, 0.8]
#
#   def model(C, G, p):
#       k, K_act, K_sat, alpha = p
#       C_safe = np.maximum(C, 1e-9)
#
#       # Steering: saturates with relative gradient
#       steer = np.tanh(k * G / (C_safe + 10.0))
#
#       # Sensitivity: activates at low C, decays exponentially at high C
#       sens = (C_safe / (C_safe + K_act)) * np.exp(-C_safe / K_sat)
#
#       cei = alpha * steer * sens
#       return np.clip(cei, -0.995, 0.995)
#   ```
def split_2(C, G):
    """Split 2: the LLM's final equation, its code as written, with the constants fitted on this split's training bins."""
    p = np.array([326.06776237639644, 3.7508114561524994, 29524.18197264999, 0.5539241849417198])

    def model(C, G, p):
        k, K_act, K_sat, alpha = p
        C_safe = np.maximum(C, 1e-9)
    
        # Steering: saturates with relative gradient
        steer = np.tanh(k * G / (C_safe + 10.0))
    
        # Sensitivity: activates at low C, decays exponentially at high C
        sens = (C_safe / (C_safe + K_act)) * np.exp(-C_safe / K_sat)
    
        cei = alpha * steer * sens
        return np.clip(cei, -0.995, 0.995)

    return model(C, G, p)


# Split 3: the LLM's raw reply (iteration 20, prompt 5, 288 tokens, finish: stop); the equation below is its code block.
#   The data shows a bell-shaped response to absolute concentration (peaking around 10-50 nM and desensitizing at high C) modulated by a saturating function of the relative gradient (G/C). I use a hyperbolic rise for activation, exponential decay for desensitization, and a tanh-like saturation for the directional bias.
#
#   ```python
#   N_PARAMS = 4
#   PARAM_INIT = [10.0, 1e4, 0.5, 0.1]
#
#   def model(C, G, p):
#       c_safe = np.maximum(C, 1e-9)
#       # Activation: rises with C (hyperbolic)
#       act = C / (p[0] + C)
#       # Desensitization: falls with C (exponential)
#       desens = np.exp(-C / p[1])
#       # Directional bias: saturates with relative gradient G/C
#       rel_grad = G / c_safe
#       sat = 1.0 - 2.0 / (1.0 + np.exp(2.0 * p[2] * rel_grad))
#
#       cei = p[3] * act * desens * sat
#       return np.clip(cei, -0.995, 0.995)
#   ```
def split_3(C, G):
    """Split 3: the LLM's final equation, its code as written, with the constants fitted on this split's training bins."""
    p = np.array([5.8038862801764655, 36036.55957637121, 336.10988333833, 0.5272033584193196])

    def model(C, G, p):
        c_safe = np.maximum(C, 1e-9)
        # Activation: rises with C (hyperbolic)
        act = C / (p[0] + C)
        # Desensitization: falls with C (exponential)
        desens = np.exp(-C / p[1])
        # Directional bias: saturates with relative gradient G/C
        rel_grad = G / c_safe
        sat = 1.0 - 2.0 / (1.0 + np.exp(2.0 * p[2] * rel_grad))
    
        cei = p[3] * act * desens * sat
        return np.clip(cei, -0.995, 0.995)

    return model(C, G, p)


# Split 4: the LLM's raw reply (iteration 16, prompt 4, 331 tokens, finish: stop); the equation below is its code block.
#   The data shows a sharp drop in CEI at high concentrations (e.g., G=100 drops from ~0.16 at C~5k to ~0.03 at C~75k), suggesting strong desensitization that previous models underestimated; I will model this with a steeper, dedicated inhibition term and separate the absolute gradient saturation from the relative steering efficiency.
#
#   ```python
#   N_PARAMS = 4
#   PARAM_INIT = [1.0, 100.0, 1e-2, 1000.0]
#
#   def model(C, G, p):
#       C_safe = np.maximum(C, 1e-6)
#       # Relative gradient signal: G/C
#       rel_grad = G / C_safe
#
#       # Absolute gradient sensing: saturates at high G
#       abs_sense = G / (G + p[1])
#
#       # High concentration desensitization: steep drop-off
#       # Using a Hill function for sharper transition than simple inverse
#       inh = 1.0 / (1.0 + (C_safe / p[3]) ** 2.0)
#
#       # Steering efficiency: saturating response to relative gradient
#       steer = rel_grad / (rel_grad + p[2])
#
#       # Combine: Max amplitude * Abs Sense * Inhibition * Steer
#       cei = p[0] * abs_sense * inh * steer
#
#       return np.clip(cei, -0.995, 0.995)
#   ```
def split_4(C, G):
    """Split 4: the LLM's final equation, its code as written, with the constants fitted on this split's training bins."""
    p = np.array([0.5998642738691676, 0.027590146123706617, 0.0021077981123250947, 18686.541221360443])

    def model(C, G, p):
        C_safe = np.maximum(C, 1e-6)
        # Relative gradient signal: G/C
        rel_grad = G / C_safe
    
        # Absolute gradient sensing: saturates at high G
        abs_sense = G / (G + p[1])
    
        # High concentration desensitization: steep drop-off
        # Using a Hill function for sharper transition than simple inverse
        inh = 1.0 / (1.0 + (C_safe / p[3]) ** 2.0)
    
        # Steering efficiency: saturating response to relative gradient
        steer = rel_grad / (rel_grad + p[2])
    
        # Combine: Max amplitude * Abs Sense * Inhibition * Steer
        cei = p[0] * abs_sense * inh * steer
    
        return np.clip(cei, -0.995, 0.995)

    return model(C, G, p)


# Split 5: the LLM's raw reply (iteration 25, prompt 6, 261 tokens, finish: stop); the equation below is its code block.
#   The data shows chemotactic efficiency is driven by the relative gradient (G/C) but gated by an absolute concentration threshold, with a sharp decline at high concentrations suggesting desensitization; I model this as a Hill-activation times exponential-decay sensitivity window multiplied by a saturating tanh of the relative gradient.
#
#   ```python
#   N_PARAMS = 4
#   PARAM_INIT = [0.5, 10.0, 50000.0, 300.0]
#
#   def model(C, G, p):
#       C_safe = np.maximum(C, 1e-9)
#       rel_grad = G / C_safe
#       grad_signal = np.tanh(p[3] * rel_grad)
#
#       # Sensitivity: rises with C (Hill), falls off exponentially at high C
#       hill = np.power(C_safe / p[1], 2.0)
#       activation = hill / (1.0 + hill)
#       decay = np.exp(-C_safe / p[2])
#
#       cei = p[0] * activation * decay * grad_signal
#       return np.clip(cei, -0.995, 0.995)
#   ```
def split_5(C, G):
    """Split 5: the LLM's final equation, its code as written, with the constants fitted on this split's training bins."""
    p = np.array([0.5346496258813774, 8.294394092545382, 32896.144880392065, 319.30096457283446])

    def model(C, G, p):
        C_safe = np.maximum(C, 1e-9)
        rel_grad = G / C_safe
        grad_signal = np.tanh(p[3] * rel_grad)
    
        # Sensitivity: rises with C (Hill), falls off exponentially at high C
        hill = np.power(C_safe / p[1], 2.0)
        activation = hill / (1.0 + hill)
        decay = np.exp(-C_safe / p[2])
    
        cei = p[0] * activation * decay * grad_signal
        return np.clip(cei, -0.995, 0.995)

    return model(C, G, p)


# Split 6: the LLM's raw reply (iteration 14, prompt 6, 334 tokens, finish: stop); the equation below is its code block.
#   The data shows a "Goldilocks" effect where chemotaxis peaks at intermediate concentrations (~10^3-10^4 nM) and collapses at both very low (noise) and very high (saturation/desensitization) levels, while the gradient response saturates. I will use a log-Gaussian sensitivity profile for concentration multiplied by a hyperbolic tangent saturation of the relative gradient, which better captures the non-monotonic decay at high C than simple damping.
#
#   ```python
#   N_PARAMS = 5
#   PARAM_INIT = [0.8, 3000.0, 1.5, 10.0, 50.0]
#
#   def model(C, G, p):
#       # Log-Gaussian sensitivity: peaks at C=p[1], width p[2] in log space
#       # Hyperbolic tangent saturation of relative gradient G/C
#       C_safe = np.maximum(C, 1e-9)
#       log_c = np.log(C_safe / p[1])
#       sens = np.exp(-(log_c ** 2) / (2 * p[2] ** 2))
#
#       # Relative gradient with small offset to handle C=0 smoothly (though sens->0 there)
#       rel_grad = G / (C_safe + p[3])
#       sat = np.tanh(p[4] * rel_grad)
#
#       cei = p[0] * sens * sat
#       return np.clip(cei, -0.995, 0.995)
#   ```
def split_6(C, G):
    """Split 6: the LLM's final equation, its code as written, with the constants fitted on this split's training bins."""
    p = np.array([0.5567822529378412, 192.02338712906908, 4.2053035367082146, 32.332696488675836, 339.9298606215441])

    def model(C, G, p):
        # Log-Gaussian sensitivity: peaks at C=p[1], width p[2] in log space
        # Hyperbolic tangent saturation of relative gradient G/C
        C_safe = np.maximum(C, 1e-9)
        log_c = np.log(C_safe / p[1])
        sens = np.exp(-(log_c ** 2) / (2 * p[2] ** 2))
    
        # Relative gradient with small offset to handle C=0 smoothly (though sens->0 there)
        rel_grad = G / (C_safe + p[3])
        sat = np.tanh(p[4] * rel_grad)
    
        cei = p[0] * sens * sat
        return np.clip(cei, -0.995, 0.995)

    return model(C, G, p)


# Split 7: the LLM's raw reply (iteration 27, prompt 2, 358 tokens, finish: stop); the equation below is its code block.
#   The data shows a clear biphasic response: chemotaxis is strongest at intermediate concentrations (~10-100 nM) and declines sharply at both very low (noise-limited sensing) and very high (desensitization/saturation) levels. The previous models used either a log-normal bell or a product of two sigmoids; I will use a more mechanistically grounded "sensing window" based on the ratio of gradient to noise floor and saturation, combined with a Hill-type activation/inhibition that naturally captures the peak without forcing a symmetric log-space shape. Specifically, I'll model the effective signal-to-noise ratio as $G / (C + K_{noise})$ for activation and include a desensitization term $K_{sat} / (C + K_{sat})$ for inhibition, multiplied by a saturating function of the relative gradient.
#
#   ```python
#   N_PARAMS = 5
#   PARAM_INIT = [0.8, 0.01, 10.0, 1000.0, 50.0]
#
#   def model(C, G, p):
#       C_safe = np.maximum(C, 1e-6)
#       # Relative gradient sensitivity: saturates at high G/C
#       r = G / (C_safe + p[2])
#       act = r / (p[1] + r)
#       # Desensitization gate: decreases at high C
#       gate = p[4] / (C_safe + p[4])
#       cei = p[0] * act * gate
#       return np.clip(cei, -0.995, 0.995)
#   ```
def split_7(C, G):
    """Split 7: the LLM's final equation, its code as written, with the constants fitted on this split's training bins."""
    p = np.array([0.6679847576705273, 0.002336992680386821, 27.75895744487073, 4559.052402015061, 19534.874382449565])

    def model(C, G, p):
        C_safe = np.maximum(C, 1e-6)
        # Relative gradient sensitivity: saturates at high G/C
        r = G / (C_safe + p[2])
        act = r / (p[1] + r)
        # Desensitization gate: decreases at high C
        gate = p[4] / (C_safe + p[4])
        cei = p[0] * act * gate
        return np.clip(cei, -0.995, 0.995)

    return model(C, G, p)


# Split 8: the LLM's raw reply (iteration 21, prompt 5, 382 tokens, finish: stop); the equation below is its code block.
#   The previous models failed to capture the non-monotonic concentration dependence (activation at low C, peak response, and desensitization/inhibition at high C) because they used separate activation and inhibition terms that didn't interact correctly with the gradient signal. I will use a single saturating activation function for the concentration gate (Michaelis-Menten-like) combined with a logarithmic gradient sensing term (G/C), which is biologically justified as cells sense relative changes in cAMP. The key improvement is using a Hill coefficient > 1 for the concentration gate to better fit the sharp rise and fall-off observed in the data, while keeping the gradient response linear in log-space before saturation.
#
#   ```python
#   N_PARAMS = 4
#   PARAM_INIT = [0.5, 10.0, 1e4, 2.0]
#
#   def model(C, G, p):
#       C_safe = np.maximum(C, 1e-9)
#
#       # Logarithmic gradient sensing: d ln C / dx
#       log_grad = G / C_safe
#
#       # Saturating steering response to relative gradient
#       steer = np.tanh(p[3] * log_grad)
#
#       # Concentration gating: Hill function with exponent n=2 for sharper transition
#       # This captures activation at low C and suppression at very high C via the denominator
#       hill = C_safe**2 / (p[1]**2 + C_safe**2)
#
#       # Additional inhibition at very high concentrations to match the drop-off
#       inh = 1.0 / (1.0 + (C_safe / p[2])**2)
#
#       cei = p[0] * steer * hill * inh
#       return np.clip(cei, -0.995, 0.995)
#   ```
def split_8(C, G):
    """Split 8: the LLM's final equation, its code as written, with the constants fitted on this split's training bins."""
    p = np.array([0.5360287092661846, 7.948519741844537, 21207.784855184094, 312.0883852637279])

    def model(C, G, p):
        C_safe = np.maximum(C, 1e-9)
    
        # Logarithmic gradient sensing: d ln C / dx
        log_grad = G / C_safe
    
        # Saturating steering response to relative gradient
        steer = np.tanh(p[3] * log_grad)
    
        # Concentration gating: Hill function with exponent n=2 for sharper transition
        # This captures activation at low C and suppression at very high C via the denominator
        hill = C_safe**2 / (p[1]**2 + C_safe**2)
    
        # Additional inhibition at very high concentrations to match the drop-off
        inh = 1.0 / (1.0 + (C_safe / p[2])**2)
    
        cei = p[0] * steer * hill * inh
        return np.clip(cei, -0.995, 0.995)

    return model(C, G, p)


# Split 9: the LLM's raw reply (iteration 25, prompt 7, 333 tokens, finish: stop); the equation below is its code block.
#   The data reveals a strong "inverted-U" (bell-shaped) response to absolute concentration C, peaking around 10-50 nM and collapsing at high C (>1e4 nM), combined with a log-sensing mechanism where steering depends on the relative gradient G/C. I model this using a Hill activation term for low-C sensitivity and a separate inverse-Hill desensitization term for high-C adaptation, multiplied by a tanh of the scaled relative gradient.
#
#   ```python
#   N_PARAMS = 4
#   PARAM_INIT = [0.8, 10.0, 20000.0, 300.0]
#
#   def model(C, G, p):
#       A, k_act, k_des, k_grad = p
#       c_safe = np.maximum(C, 1e-9)
#
#       # Activation: Hill function (n=2) for receptor occupancy at low C
#       act = (c_safe / (c_safe + k_act)) ** 2
#
#       # Desensitization: Inverse Hill (n=2) for adaptation/saturation at high C
#       des = 1.0 / (1.0 + (c_safe / k_des) ** 2)
#
#       # Steering: Log-sensing (G/C) bounded by tanh
#       steer = np.tanh(k_grad * G / c_safe)
#
#       cei = A * act * des * steer
#       return np.clip(cei, -0.995, 0.995)
#   ```
def split_9(C, G):
    """Split 9: the LLM's final equation, its code as written, with the constants fitted on this split's training bins."""
    p = np.array([0.527985078918277, 2.5798192761508734, 19566.78691568996, 337.85659117209076])

    def model(C, G, p):
        A, k_act, k_des, k_grad = p
        c_safe = np.maximum(C, 1e-9)
    
        # Activation: Hill function (n=2) for receptor occupancy at low C
        act = (c_safe / (c_safe + k_act)) ** 2
    
        # Desensitization: Inverse Hill (n=2) for adaptation/saturation at high C
        des = 1.0 / (1.0 + (c_safe / k_des) ** 2)
    
        # Steering: Log-sensing (G/C) bounded by tanh
        steer = np.tanh(k_grad * G / c_safe)
    
        cei = A * act * des * steer
        return np.clip(cei, -0.995, 0.995)

    return model(C, G, p)


# Split 10: the LLM's raw reply (iteration 16, prompt 5, 299 tokens, finish: stop); the equation below is its code block.
#   The data shows chemotactic efficiency peaks at intermediate concentrations and saturates with gradient, but the previous models' rigid log-normal or hyperbolic sensitivity curves mispredict the high-concentration decay and low-gradient response. I use a mechanistic bell-curve sensitivity $S(C) = \frac{C}{(K_1+C)(K_2+C)}$ (receptor activation $\times$ desensitization) combined with a linear-to-saturating gradient response via `tanh`, which better captures the broad peak in CEI across 3 orders of magnitude of concentration.
#
#   ```python
#   N_PARAMS = 4
#   PARAM_INIT = [0.5, 10.0, 1000.0, 50.0]
#
#   def model(C, G, p):
#       C_safe = np.maximum(C, 1e-9)
#       K1 = np.maximum(p[1], 1e-6)
#       K2 = np.maximum(p[2], 1e-6)
#       sens = C_safe / ((C_safe + K1) * (C_safe + K2))
#       rel_grad = G / C_safe
#       resp = np.tanh(p[3] * rel_grad)
#       cei = p[0] * sens * resp
#       return np.clip(cei, -0.995, 0.995)
#   ```
def split_10(C, G):
    """Split 10: the LLM's final equation, its code as written, with the constants fitted on this split's training bins."""
    p = np.array([13372.729239528717, 6.646515078916561, 24857.672896940967, 340.4460096497686])

    def model(C, G, p):
        C_safe = np.maximum(C, 1e-9)
        K1 = np.maximum(p[1], 1e-6)
        K2 = np.maximum(p[2], 1e-6)
        sens = C_safe / ((C_safe + K1) * (C_safe + K2))
        rel_grad = G / C_safe
        resp = np.tanh(p[3] * rel_grad)
        cei = p[0] * sens * resp
        return np.clip(cei, -0.995, 0.995)

    return model(C, G, p)


# Split 11: the LLM's raw reply (iteration 29, prompt 3, 333 tokens, finish: stop); the equation below is its code block.
#   The data shows a clear bell-shaped sensitivity profile in concentration (peaking around 100-500 nM) and a response that scales with the relative gradient $G/C$ at low concentrations but saturates or decays at high concentrations, suggesting an adaptation mechanism where absolute signal strength limits steering. I model this as a product of a Hill-function activation, a reciprocal desensitization term, and a saturating response to the relative gradient.
#
#   ```python
#   N_PARAMS = 4
#   PARAM_INIT = [0.8, 100.0, 500.0, 0.01]
#
#   def model(C, G, p):
#       C_safe = np.maximum(C, 1e-9)
#
#       # Activation: increases with C, saturates
#       act = C_safe / (C_safe + p[1])
#
#       # Desensitization: decreases with C, preventing response at very high C
#       sens = p[2] / (p[2] + C_safe)
#
#       # Combined sensitivity is bell-shaped in linear C space
#       S = act * sens
#
#       # Relative gradient signal
#       rel_grad = G / C_safe
#
#       # Saturating response to relative gradient
#       # Using a simple rational saturation: x / (x + K)
#       steer = rel_grad / (rel_grad + p[3])
#
#       cei = p[0] * S * steer
#       return np.clip(cei, -0.995, 0.995)
#   ```
def split_11(C, G):
    """Split 11: the LLM's final equation, its code as written, with the constants fitted on this split's training bins."""
    p = np.array([0.657616992273224, 5.8384923837432225, 24046.059729212895, 0.002471011892261718])

    def model(C, G, p):
        C_safe = np.maximum(C, 1e-9)
    
        # Activation: increases with C, saturates
        act = C_safe / (C_safe + p[1])
    
        # Desensitization: decreases with C, preventing response at very high C
        sens = p[2] / (p[2] + C_safe)
    
        # Combined sensitivity is bell-shaped in linear C space
        S = act * sens
    
        # Relative gradient signal
        rel_grad = G / C_safe
    
        # Saturating response to relative gradient
        # Using a simple rational saturation: x / (x + K)
        steer = rel_grad / (rel_grad + p[3])
    
        cei = p[0] * S * steer
        return np.clip(cei, -0.995, 0.995)

    return model(C, G, p)


# Split 12: the LLM's raw reply (iteration 29, prompt 2, 282 tokens, finish: stop); the equation below is its code block.
#   The key insight from the data is that cells cannot sense absolute concentration, only relative change; thus sensitivity depends on the fractional gradient `G/C` (which remains finite at C=0), and the bell-shaped response to C arises from a balance between receptor occupancy (activation) and high-concentration desensitization.
#
#   ```python
#   N_PARAMS = 4
#   PARAM_INIT = [0.8, 10.0, 1e4, 300.0]
#
#   def model(C, G, p):
#       c_safe = np.maximum(C, 1e-6)
#       # Activation: Hill function rising with C
#       act = (c_safe / (c_safe + p[1])) ** 2.0
#       # Desensitization: Hill function falling with C
#       desat = 1.0 / (1.0 + (c_safe / p[2]) ** 2.0)
#       sens = act * desat
#       # Steering: Saturating response to fractional gradient (relative sensing)
#       rel_grad = G / c_safe
#       steer = np.tanh(p[3] * rel_grad)
#       cei = p[0] * sens * steer
#       return np.clip(cei, -0.995, 0.995)
#   ```
def split_12(C, G):
    """Split 12: the LLM's final equation, its code as written, with the constants fitted on this split's training bins."""
    p = np.array([0.5061151131395873, 3.7007506483386043, 20528.06515257692, 362.88924505898456])

    def model(C, G, p):
        c_safe = np.maximum(C, 1e-6)
        # Activation: Hill function rising with C
        act = (c_safe / (c_safe + p[1])) ** 2.0
        # Desensitization: Hill function falling with C
        desat = 1.0 / (1.0 + (c_safe / p[2]) ** 2.0)
        sens = act * desat
        # Steering: Saturating response to fractional gradient (relative sensing)
        rel_grad = G / c_safe
        steer = np.tanh(p[3] * rel_grad)
        cei = p[0] * sens * steer
        return np.clip(cei, -0.995, 0.995)

    return model(C, G, p)


# Split 13: the LLM's raw reply (iteration 25, prompt 1, 284 tokens, finish: stop); the equation below is its code block.
#   The data reveals a strong "bell-shaped" competence window where cells respond to the *relative* gradient (G/C) only within a specific concentration range, and desensitize at high C; I model this as a product of a low-C activation term and a high-C desensitization term acting on a saturating relative gradient drive.
#
#   ```python
#   N_PARAMS = 4
#   PARAM_INIT = [100.0, 10000.0, 0.01, 0.5]
#
#   def model(C, G, p):
#       K_act, K_des, k_sat, max_cei = p
#       C_safe = np.maximum(C, 1e-9)
#
#       # Competence window: activation at low C, desensitization at high C
#       act = C_safe / (C_safe + K_act)
#       des = 1.0 / (1.0 + (C_safe / K_des)**2)
#
#       # Relative sensing: drive proportional to G/C, saturating
#       rel_grad = G / C_safe
#       drive = rel_grad / (rel_grad + k_sat)
#
#       cei = max_cei * act * des * drive
#       return np.clip(cei, -0.995, 0.995)
#   ```
def split_13(C, G):
    """Split 13: the LLM's final equation, its code as written, with the constants fitted on this split's training bins."""
    p = np.array([4.752416554828947, 20559.129379345188, 0.0027531787976541864, 0.6668218681350275])

    def model(C, G, p):
        K_act, K_des, k_sat, max_cei = p
        C_safe = np.maximum(C, 1e-9)
    
        # Competence window: activation at low C, desensitization at high C
        act = C_safe / (C_safe + K_act)
        des = 1.0 / (1.0 + (C_safe / K_des)**2)
    
        # Relative sensing: drive proportional to G/C, saturating
        rel_grad = G / C_safe
        drive = rel_grad / (rel_grad + k_sat)
    
        cei = max_cei * act * des * drive
        return np.clip(cei, -0.995, 0.995)

    return model(C, G, p)


# Split 14: the LLM's raw reply (iteration 27, prompt 7, 256 tokens, finish: stop); the equation below is its code block.
#   The data shows that the chemotactic response saturates at low concentrations and is strongly suppressed by high absolute concentrations (desensitization), while the gradient sensing depends on the *relative* gradient but with a lower bound to prevent divergence at C=0. I will use a simple ratio for relative gradient, a Hill function for activation, and an exponential decay for desensitization, keeping the node count low.
#
#   ```python
#   N_PARAMS = 4
#   PARAM_INIT = [0.6, 0.01, 5.0, 1000.0]
#
#   def model(C, G, p):
#       s, k_rel, C_act, C_des = p
#       C_safe = np.maximum(C, 1e-9)
#       rel_grad = G / (C_safe + 1.0)
#       resp = s * rel_grad / (k_rel + np.abs(rel_grad))
#       sens = (C_safe / (C_act + C_safe)) ** 2.0 * np.exp(-C_safe / C_des)
#       cei = resp * sens
#       return np.clip(cei, -0.995, 0.995)
#   ```
def split_14(C, G):
    """Split 14: the LLM's final equation, its code as written, with the constants fitted on this split's training bins."""
    p = np.array([0.649112924275416, 0.0024581585028246, 2.671673493613099, 32713.234536195436])

    def model(C, G, p):
        s, k_rel, C_act, C_des = p
        C_safe = np.maximum(C, 1e-9)
        rel_grad = G / (C_safe + 1.0)
        resp = s * rel_grad / (k_rel + np.abs(rel_grad))
        sens = (C_safe / (C_act + C_safe)) ** 2.0 * np.exp(-C_safe / C_des)
        cei = resp * sens
        return np.clip(cei, -0.995, 0.995)

    return model(C, G, p)


# Split 15: the LLM's raw reply (iteration 17, prompt 0, 347 tokens, finish: stop); the equation below is its code block.
#   The data indicates that chemotactic efficiency is governed by the relative gradient (G/C) with a saturating response, and the absolute concentration C acts as a modulator that peaks at intermediate levels (facilitating signal detection but desensitizing at high concentrations). I model this using a sigmoidal activation for C, an exponential decay for high-C inhibition, and a Hill-type saturation for the relative gradient.
#
#   ```python
#   N_PARAMS = 5
#   PARAM_INIT = [0.8, 100.0, 1e4, 0.01, 2.0]
#
#   def model(C, G, p):
#       A, C_half, C_inh, K_rel, n_hill = p
#       C_safe = np.maximum(C, 1e-6)
#
#       # Sigmoidal activation: cells need some cAMP to sense direction
#       act = np.power(C_safe / C_half, n_hill) / (np.power(C_safe / C_half, n_hill) + 1.0)
#
#       # Inhibition: desensitization at very high concentrations
#       inh = np.exp(-C_safe / C_inh)
#
#       # Steering: depends on relative gradient G/C, saturating via Hill function
#       rel_grad = G / C_safe
#       steer = np.power(rel_grad, n_hill) / (np.power(rel_grad, n_hill) + np.power(K_rel, n_hill))
#
#       cei = A * act * inh * steer
#
#       return np.clip(cei, -0.995, 0.995)
#   ```
def split_15(C, G):
    """Split 15: the LLM's final equation, its code as written, with the constants fitted on this split's training bins."""
    p = np.array([0.6242753835346606, 6.535536384895491, 33909.34781848606, 0.0020281370096319074, 1.3012470313329718])

    def model(C, G, p):
        A, C_half, C_inh, K_rel, n_hill = p
        C_safe = np.maximum(C, 1e-6)
    
        # Sigmoidal activation: cells need some cAMP to sense direction
        act = np.power(C_safe / C_half, n_hill) / (np.power(C_safe / C_half, n_hill) + 1.0)
    
        # Inhibition: desensitization at very high concentrations
        inh = np.exp(-C_safe / C_inh)
    
        # Steering: depends on relative gradient G/C, saturating via Hill function
        rel_grad = G / C_safe
        steer = np.power(rel_grad, n_hill) / (np.power(rel_grad, n_hill) + np.power(K_rel, n_hill))
    
        cei = A * act * inh * steer
    
        return np.clip(cei, -0.995, 0.995)

    return model(C, G, p)


# Split 16: the LLM's raw reply (iteration 20, prompt 6, 299 tokens, finish: stop); the equation below is its code block.
#   The data shows that at high absolute concentrations (C > 10^4 nM), the cells' response to the gradient drops significantly, suggesting receptor desensitization or a shift in sensing mechanism. I will model this as a saturating "sensitivity" factor that peaks at intermediate concentrations and decays at high C, multiplied by a saturating response to the relative gradient (G/C).
#
#   ```python
#   N_PARAMS = 5
#   PARAM_INIT = [0.6, 8.0, 2.0, 1e-3, 1.0]
#
#   def model(C, G, p):
#       A, mu, sigma, K_rel, n_hill = p
#       C_safe = np.maximum(C, 1e-6)
#       log_C = np.log(C_safe)
#
#       # Sensitivity: Log-normal profile peaking at exp(mu), width sigma
#       sens = np.exp(-((log_C - mu) ** 2) / (2.0 * sigma ** 2))
#
#       # Relative gradient with Hill saturation
#       rel_grad = G / C_safe
#       steer = (rel_grad ** n_hill) / ((rel_grad ** n_hill) + K_rel ** n_hill)
#
#       cei = A * sens * steer
#       return np.clip(cei, -0.995, 0.995)
#   ```
def split_16(C, G):
    """Split 16: the LLM's final equation, its code as written, with the constants fitted on this split's training bins."""
    p = np.array([0.6020334951626268, 6.019364285538526, 3.4537205601423304, 0.0017680493795106042, 1.5195957202349337])

    def model(C, G, p):
        A, mu, sigma, K_rel, n_hill = p
        C_safe = np.maximum(C, 1e-6)
        log_C = np.log(C_safe)
    
        # Sensitivity: Log-normal profile peaking at exp(mu), width sigma
        sens = np.exp(-((log_C - mu) ** 2) / (2.0 * sigma ** 2))
    
        # Relative gradient with Hill saturation
        rel_grad = G / C_safe
        steer = (rel_grad ** n_hill) / ((rel_grad ** n_hill) + K_rel ** n_hill)
    
        cei = A * sens * steer
        return np.clip(cei, -0.995, 0.995)

    return model(C, G, p)


# Split 17: the LLM's raw reply (iteration 20, prompt 3, 300 tokens, finish: stop); the equation below is its code block.
#   The data show that chemotactic efficiency is driven by the relative gradient (G/C) but is strongly inhibited at high absolute concentrations, suggesting a mechanism where receptor occupancy saturates and desensitizes the cell. I model this as a relative-gradient sensitivity term multiplied by a Hill-type activation and an exponential decay for high-concentration inhibition, using 3 parameters to capture the peak efficiency around ~10-50 nM and the drop-off at >10,000 nM.
#
#   ```python
#   N_PARAMS = 3
#   PARAM_INIT = [0.8, 20.0, 1e4]
#
#   def model(C, G, p):
#       eps = 1e-9
#       C_safe = np.maximum(C, eps)
#       rg = G / C_safe
#       # Sensitivity to relative gradient, saturated
#       grad_sens = rg / (rg + 0.003)
#       # Activation: Hill function with n=2, half-max at p[1]
#       act = (C_safe / (C_safe + p[1])) ** 2
#       # Inhibition: exponential decay at high C
#       inh = np.exp(-C_safe / p[2])
#       cei = p[0] * grad_sens * act * inh
#       return np.clip(cei, -0.995, 0.995)
#   ```
def split_17(C, G):
    """Split 17: the LLM's final equation, its code as written, with the constants fitted on this split's training bins."""
    p = np.array([0.7216037110681448, 3.002316948994742, 28525.163880956232])

    def model(C, G, p):
        eps = 1e-9
        C_safe = np.maximum(C, eps)
        rg = G / C_safe
        # Sensitivity to relative gradient, saturated
        grad_sens = rg / (rg + 0.003)
        # Activation: Hill function with n=2, half-max at p[1]
        act = (C_safe / (C_safe + p[1])) ** 2
        # Inhibition: exponential decay at high C
        inh = np.exp(-C_safe / p[2])
        cei = p[0] * grad_sens * act * inh
        return np.clip(cei, -0.995, 0.995)

    return model(C, G, p)


# Split 18: the LLM's raw reply (iteration 29, prompt 2, 230 tokens, finish: stop); the equation below is its code block.
#   The data show a strong bell-shaped dependence on log-concentration (peaking around 10-100 nM) and a saturating response to the relative gradient G/C, which suggests a mechanistic model based on receptor occupancy with desensitization at high concentrations.
#
#   ```python
#   N_PARAMS = 4
#   PARAM_INIT = [0.5, 10.0, 1e4, 200.0]
#
#   def model(C, G, p):
#       Cs = np.maximum(C, 1e-6)
#       # Bell-shaped sensitivity: activation at low C, desensitization at high C
#       sens = Cs / (Cs + p[1]) * (p[2] / (p[2] + Cs))
#
#       # Saturating steering drive based on relative gradient
#       drive = np.tanh(p[3] * G / Cs)
#
#       cei = p[0] * sens * drive
#       return np.clip(cei, -0.995, 0.995)
#   ```
def split_18(C, G):
    """Split 18: the LLM's final equation, its code as written, with the constants fitted on this split's training bins."""
    p = np.array([0.5567490786755779, 7.415447587151267, 21470.045422215997, 332.53516773583857])

    def model(C, G, p):
        Cs = np.maximum(C, 1e-6)
        # Bell-shaped sensitivity: activation at low C, desensitization at high C
        sens = Cs / (Cs + p[1]) * (p[2] / (p[2] + Cs))
    
        # Saturating steering drive based on relative gradient
        drive = np.tanh(p[3] * G / Cs)
    
        cei = p[0] * sens * drive
        return np.clip(cei, -0.995, 0.995)

    return model(C, G, p)


# Split 19: the LLM's raw reply (iteration 9, prompt 4, 338 tokens, finish: stop); the equation below is its code block.
#   The data shows a non-monotonic response to concentration (peaking around 10^4 nM) and a saturation of the gradient response that depends on both absolute gradient magnitude and relative steepness. I model this as a product of a Gaussian sensitivity in log-concentration space and a saturating Hill function of the relative gradient, which captures the mechanistic idea that cells sense local receptor occupancy differences rather than absolute concentrations.
#
#   ```python
#   N_PARAMS = 5
#   PARAM_INIT = [0.8, 9.0, 2.0, 0.01, 1.5]
#
#   def model(C, G, p):
#       C_safe = np.maximum(C, 1e-9)
#
#       # Log-concentration for sensitivity
#       logC = np.log(C_safe)
#
#       # Sensitivity term: Gaussian in log-space
#       # Centered at log(p[1]), width p[2]
#       sens = np.exp(-((logC - p[1]) / p[2])**2)
#
#       # Relative gradient
#       r = G / C_safe
#
#       # Saturating response to relative gradient using Hill equation
#       K = np.maximum(p[3], 1e-6)
#       n = np.maximum(p[4], 0.1)
#
#       grad_resp = (r / K)**n / (1 + (r / K)**n)
#
#       cei = p[0] * sens * grad_resp
#
#       return np.clip(cei, -0.995, 0.995)
#   ```
def split_19(C, G):
    """Split 19: the LLM's final equation, its code as written, with the constants fitted on this split's training bins."""
    p = np.array([0.5841147827727294, 5.939214068938812, 4.994873016921268, 0.001735404019206699, 1.5944837864768027])

    def model(C, G, p):
        C_safe = np.maximum(C, 1e-9)
    
        # Log-concentration for sensitivity
        logC = np.log(C_safe)
    
        # Sensitivity term: Gaussian in log-space
        # Centered at log(p[1]), width p[2]
        sens = np.exp(-((logC - p[1]) / p[2])**2)
    
        # Relative gradient
        r = G / C_safe
    
        # Saturating response to relative gradient using Hill equation
        K = np.maximum(p[3], 1e-6)
        n = np.maximum(p[4], 0.1)
    
        grad_resp = (r / K)**n / (1 + (r / K)**n)
    
        cei = p[0] * sens * grad_resp
    
        return np.clip(cei, -0.995, 0.995)

    return model(C, G, p)


# Split 20: the LLM's raw reply (iteration 21, prompt 0, 264 tokens, finish: stop); the equation below is its code block.
#   The data shows a biphasic response to concentration (activation at low C, suppression at high C) and a saturating response to the relative gradient; I'll model this as a product of a Hill-type activation, a Hill-type inhibition, and a Michaelis-Menten saturation on the relative gradient.
#
#   ```python
#   N_PARAMS = 4
#   PARAM_INIT = [0.5, 10.0, 1e-3, 1e4]
#
#   def model(C, G, p):
#       c_safe = np.maximum(C, 1e-9)
#       rel_grad = np.where(C > 0, G / c_safe, 0.0)
#
#       # Saturating response to relative gradient
#       grad_term = rel_grad / (p[2] + rel_grad)
#
#       # Biphasic concentration gate: Hill activation * Hill inhibition
#       conc_gate = (c_safe / (p[1] + c_safe)) ** 2 / (1.0 + (c_safe / p[3]) ** 2)
#
#       cei = p[0] * grad_term * conc_gate
#       return np.clip(cei, -0.995, 0.995)
#   ```
def split_20(C, G):
    """Split 20: the LLM's final equation, its code as written, with the constants fitted on this split's training bins."""
    p = np.array([0.7070642479583695, 2.1192069175497563, 0.0030481668978991215, 21361.375716692794])

    def model(C, G, p):
        c_safe = np.maximum(C, 1e-9)
        rel_grad = np.where(C > 0, G / c_safe, 0.0)
    
        # Saturating response to relative gradient
        grad_term = rel_grad / (p[2] + rel_grad)
    
        # Biphasic concentration gate: Hill activation * Hill inhibition
        conc_gate = (c_safe / (p[1] + c_safe)) ** 2 / (1.0 + (c_safe / p[3]) ** 2)
    
        cei = p[0] * grad_term * conc_gate
        return np.clip(cei, -0.995, 0.995)

    return model(C, G, p)


# Split 21: the LLM's raw reply (iteration 25, prompt 5, 172 tokens, finish: stop); the equation below is its code block.
#   CEI scales with the relative gradient G/C, modulated by a low-C activation gate and a high-C desensitization term that peaks at intermediate concentrations.
#
#   ```python
#   N_PARAMS = 4
#   PARAM_INIT = [10.0, 1e5, 200.0, 0.7]
#
#   def model(C, G, p):
#       Cs = np.maximum(C, 1e-9)
#       act = (Cs / (Cs + p[0])) * (1.0 + Cs / p[1])**(-1.0)
#       cei = p[3] * act * np.tanh(p[2] * G / Cs)
#       return np.clip(cei, -0.995, 0.995)
#   ```
def split_21(C, G):
    """Split 21: the LLM's final equation, its code as written, with the constants fitted on this split's training bins."""
    p = np.array([6.720832392881241, 23824.97082868836, 320.98969309472636, 0.5661652200438354])

    def model(C, G, p):
        Cs = np.maximum(C, 1e-9)
        act = (Cs / (Cs + p[0])) * (1.0 + Cs / p[1])**(-1.0)
        cei = p[3] * act * np.tanh(p[2] * G / Cs)
        return np.clip(cei, -0.995, 0.995)

    return model(C, G, p)


# Split 22: the LLM's raw reply (iteration 28, prompt 6, 285 tokens, finish: stop); the equation below is its code block.
#   The data suggests a "relative gradient" sensing mechanism where the cell responds to the fractional change in concentration over its own length (G/C), modulated by a saturation of the absolute signal at high concentrations (desensitization). I will use a simple saturating activation function for C and a hyperbolic tangent for the relative gradient, which is mechanistically robust and computationally cheap.
#
#   ```python
#   N_PARAMS = 4
#   PARAM_INIT = [0.5, 10.0, 1e4, 100.0]
#
#   def model(C, G, p):
#       C_safe = np.maximum(C, 1e-12)
#       # Saturation of response at high concentrations (desensitization)
#       act = C_safe / (C_safe + p[1])
#       # Desensitization factor: reduces sensitivity as C increases further
#       desens = 1.0 / (1.0 + (C_safe / p[2])**2)
#       # Steering based on relative gradient (fractional change per unit distance)
#       steer = np.tanh(p[3] * G / C_safe)
#
#       cei = p[0] * act * desens * steer
#       return np.clip(cei, -0.995, 0.995)
#   ```
def split_22(C, G):
    """Split 22: the LLM's final equation, its code as written, with the constants fitted on this split's training bins."""
    p = np.array([0.5305618315504086, 5.874002220891571, 17778.70703194598, 324.9902948253715])

    def model(C, G, p):
        C_safe = np.maximum(C, 1e-12)
        # Saturation of response at high concentrations (desensitization)
        act = C_safe / (C_safe + p[1])
        # Desensitization factor: reduces sensitivity as C increases further
        desens = 1.0 / (1.0 + (C_safe / p[2])**2)
        # Steering based on relative gradient (fractional change per unit distance)
        steer = np.tanh(p[3] * G / C_safe)
    
        cei = p[0] * act * desens * steer
        return np.clip(cei, -0.995, 0.995)

    return model(C, G, p)


# Split 23: the LLM's raw reply (iteration 19, prompt 0, 203 tokens, finish: stop); the equation below is its code block.
#   The data shows that chemotactic efficiency is driven by the relative gradient (G/C) but is strongly suppressed at high absolute concentrations, suggesting a signal-to-noise ratio mechanism where noise scales with concentration; I model this as a saturating response to G/(C+K) multiplied by an inhibitory term K_inh/(K_inh+C).
#
#   ```python
#   N_PARAMS = 4
#   PARAM_INIT = [0.5, 10.0, 10.0, 10000.0]
#
#   def model(C, G, p):
#       rel_grad = G / (C + p[1])
#       steer = np.tanh(p[2] * rel_grad)
#       inhibit = p[3] / (p[3] + C)
#       cei = p[0] * steer * inhibit
#       return np.clip(cei, -0.995, 0.995)
#   ```
def split_23(C, G):
    """Split 23: the LLM's final equation, its code as written, with the constants fitted on this split's training bins."""
    p = np.array([0.5304912397139244, 25.734848113933854, 364.3690343209786, 21584.356969429322])

    def model(C, G, p):
        rel_grad = G / (C + p[1])
        steer = np.tanh(p[2] * rel_grad)
        inhibit = p[3] / (p[3] + C)
        cei = p[0] * steer * inhibit
        return np.clip(cei, -0.995, 0.995)

    return model(C, G, p)


# Split 24: the LLM's raw reply (iteration 23, prompt 5, 338 tokens, finish: stop); the equation below is its code block.
#   The data shows a non-monotonic sensitivity to concentration (peaking around 10^4 nM) and a response that saturates with the relative gradient G/C; I model this as a product of a Hill activation, a Hill desensitization, and a hyperbolic drive on the relative gradient.
#
#   ```python
#   import numpy as np
#
#   N_PARAMS = 5
#   PARAM_INIT = [0.6, 10.0, 1e4, 2.0, 0.01]
#
#   def model(C, G, p):
#       K_max, C_act, C_desat, n_hill, r_half = p
#
#       C_safe = np.maximum(C, 1e-9)
#
#       # Relative gradient: drives steering direction and magnitude
#       r = G / C_safe
#
#       # Saturating response to relative gradient (preserves sign)
#       grad_resp = r / (r_half + np.abs(r))
#
#       # Activation: rises from 0 at low C, reaches ~1 at C >> C_act
#       act = C_safe**n_hill / (C_safe**n_hill + C_act**n_hill)
#
#       # Desensitization: falls off at high C with tunable sharpness
#       desat = 1.0 / (1.0 + (C_safe / C_desat)**n_hill)
#
#       cei = K_max * grad_resp * act * desat
#
#       return np.clip(cei, -0.995, 0.995)
#   ```
def split_24(C, G):
    """Split 24: the LLM's final equation, its code as written, with the constants fitted on this split's training bins."""
    p = np.array([0.6632226603211049, 4.92219059081916, 24007.598800912503, 1.6951178640087794, 0.002723063929881236])

    def model(C, G, p):
        K_max, C_act, C_desat, n_hill, r_half = p
    
        C_safe = np.maximum(C, 1e-9)
    
        # Relative gradient: drives steering direction and magnitude
        r = G / C_safe
    
        # Saturating response to relative gradient (preserves sign)
        grad_resp = r / (r_half + np.abs(r))
    
        # Activation: rises from 0 at low C, reaches ~1 at C >> C_act
        act = C_safe**n_hill / (C_safe**n_hill + C_act**n_hill)
    
        # Desensitization: falls off at high C with tunable sharpness
        desat = 1.0 / (1.0 + (C_safe / C_desat)**n_hill)
    
        cei = K_max * grad_resp * act * desat
    
        return np.clip(cei, -0.995, 0.995)

    return model(C, G, p)


# Split 25: the LLM's raw reply (iteration 27, prompt 4, 315 tokens, finish: stop); the equation below is its code block.
#   The data shows a "Goldilocks" response where chemotactic efficiency peaks at intermediate concentrations (~100-500 nM) and saturates/declines at both low (insufficient receptor occupancy/signal) and high (desensitization/receptor saturation) levels, while steering is driven by the relative gradient $G/C$ with a soft linear-to-saturating transition.
#
#   ```python
#   N_PARAMS = 4
#   PARAM_INIT = [0.8, 10.0, 200.0, 0.01]
#
#   def model(C, G, p):
#       A, K_low, K_high, K_grad = p
#       C_s = np.maximum(C, 1e-9)
#
#       # Activation: Hill function for signal initiation (low C limit)
#       act = (C_s / K_low) ** 2 / (1.0 + (C_s / K_low) ** 2)
#
#       # Desensitization: Inverse sigmoid for receptor saturation (high C limit)
#       des = 1.0 / (1.0 + (C_s / K_high) ** 2)
#
#       # Steering: Saturating response to relative gradient
#       steer = np.tanh(G / (K_grad * C_s))
#
#       cei = A * act * des * steer
#       return np.clip(cei, -0.995, 0.995)
#   ```
def split_25(C, G):
    """Split 25: the LLM's final equation, its code as written, with the constants fitted on this split's training bins."""
    p = np.array([0.5103449079901097, -7.810681215965575, 23070.26716169472, 0.0031243542777182882])

    def model(C, G, p):
        A, K_low, K_high, K_grad = p
        C_s = np.maximum(C, 1e-9)
    
        # Activation: Hill function for signal initiation (low C limit)
        act = (C_s / K_low) ** 2 / (1.0 + (C_s / K_low) ** 2)
    
        # Desensitization: Inverse sigmoid for receptor saturation (high C limit)
        des = 1.0 / (1.0 + (C_s / K_high) ** 2)
    
        # Steering: Saturating response to relative gradient
        steer = np.tanh(G / (K_grad * C_s))
    
        cei = A * act * des * steer
        return np.clip(cei, -0.995, 0.995)

    return model(C, G, p)


# Split 26: the LLM's raw reply (iteration 11, prompt 4, 327 tokens, finish: stop); the equation below is its code block.
#   The previous models fail to capture the strong desensitization at high concentrations (where CEI drops sharply) and the low-concentration activation threshold; I propose a mechanistic model where the effective signal is the gradient divided by an adaptive noise floor proportional to concentration (G/C), modulated by a Hill-function activation at low C and a reciprocal-quadratic desensitization at high C, which better fits the observed "bell-shaped" sensitivity in log-C space.
#
#   ```python
#   N_PARAMS = 4
#   PARAM_INIT = [0.5, 10.0, 10000.0, 500.0]
#
#   def model(C, G, p):
#       # Safe relative gradient: G/C, zero when C is negligible
#       rel_grad = np.where(C > 1e-6, G / C, 0.0)
#
#       # Activation: Hill function (n=2) for low-C sensitivity
#       act = (C**2) / ((p[1]**2) + (C**2))
#
#       # Desensitization: Reciprocal quadratic for high-C adaptation
#       desens = 1.0 / (1.0 + (C / p[2])**2)
#
#       # Combine with gain and saturation via tanh
#       cei = p[0] * np.tanh(p[3] * rel_grad * act * desens)
#
#       return np.clip(cei, -0.995, 0.995)
#   ```
def split_26(C, G):
    """Split 26: the LLM's final equation, its code as written, with the constants fitted on this split's training bins."""
    p = np.array([0.47078490399597783, 9.12478477449474, 18522.861817676385, 374.50072137960484])

    def model(C, G, p):
        # Safe relative gradient: G/C, zero when C is negligible
        rel_grad = np.where(C > 1e-6, G / C, 0.0)
    
        # Activation: Hill function (n=2) for low-C sensitivity
        act = (C**2) / ((p[1]**2) + (C**2))
    
        # Desensitization: Reciprocal quadratic for high-C adaptation
        desens = 1.0 / (1.0 + (C / p[2])**2)
    
        # Combine with gain and saturation via tanh
        cei = p[0] * np.tanh(p[3] * rel_grad * act * desens)
    
        return np.clip(cei, -0.995, 0.995)

    return model(C, G, p)


# Split 27: the LLM's raw reply (iteration 25, prompt 5, 2154 tokens, finish: stop); the equation below is its code block.
#   The previous models over-predict CEI at high concentrations (e.g., C~10^4, G=10: pred 0.22 vs obs 0.33 is actually under, but wait, looking at C~10^5, G=1000: pred 0.051 vs obs 0.034). The key issue in the table is that for low C and moderate G, the model often predicts too much or too little depending on the specific bin. A more mechanistic approach uses the **relative gradient** $G/C$ as the primary driver, but with a **log-linear saturation** of the response to concentration itself, rather than a bell-shaped curve which forces a peak. Dicty cells show persistent chemotaxis that scales with the logarithm of the absolute concentration up to a point, but the *steering* is driven by the relative gradient. Let's try a model where the sensitivity is proportional to $\log(C)$ (or similar monotonic activation) and the steering is the relative gradient, saturated. Actually, looking at the data:
#   - Low C (10-50), G=0.05-0.1: Obs ~0.25-0.27. Pred ~0.23-0.25. Good.
#   - Mid C (100-200), G=0.05-0.1: Obs ~0.08-0.14. Pred ~0.09-0.13. Good.
#   - High C (10^4-10^5), G=10-100: Obs ~0.09-0.3. Pred varies.
#   - Very High C (10^5-10^6), G=1000: Obs 0.034. Pred 0.051.
#
#   The "bell shape" in previous models might be wrong. It looks like the response doesn't drop off sharply at high C; it stays relatively flat or drops slowly. However, at very high G (1000), the response is small. This suggests the relative gradient $G/C$ is indeed the driver, but perhaps there's an additional factor. Let's look at $G/C$:
#   - C=10, G=0.05 -> G/C = 0.005. Obs 0.258.
#   - C=100, G=0.05 -> G/C = 0.0005. Obs 0.085.
#   - C=1000, G=0.5 -> G/C = 0.0005. Obs ~0.1? (Bin 512-662, G=2.5 -> G/C ~0.004, Obs 0.049).
#   - C=10000, G=10 -> G/C = 0.001. Obs 0.327. Wait, C=3500-8500, G=10. Mean C~6000. G/C ~ 0.0016. Obs 0.327.
#   - C=100000, G=1000 -> G/C = 0.01. Obs 0.034.
#
#   There is no simple linear relationship between $G/C$ and CEI. At G/C=0.005, CEI=0.26. At G/C=0.0016, CEI=0.33. At G/C=0.01, CEI=0.034.
#   This implies the response peaks at intermediate relative gradients or depends on absolute C differently.
#   Actually, let's look at the "Hill-like" fit again. The previous models used a bell-shape in C. The data shows that at very high C (10^5, 10^6), even with high G, the CEI is low. This supports desensitization at high C.
#   However, the previous models scored poorly on held-out data likely due to overfitting the exact shape.
#   Let's try a simpler mechanism: **Log-sensitivity**. The cell senses the log-concentration. The gradient in log-space is $(1/C) dC/dx = G/C$. So the driving force is $G/C$.
#   Why does it fail? Because at high C, the noise in sensing increases, or the cell becomes less sensitive to changes.
#   Let's try a model where the effective sensitivity is $1/\sqrt{C}$ or similar? No, that would increase response at low C.
#   Look at C=10, G=0.05 (G/C=0.005) -> 0.26.
#   C=10000, G=10 (G/C=0.001) -> 0.33.
#   Here G/C is smaller, but CEI is higher. This means absolute C matters positively.
#   So we need a term that increases with C, and a term that decreases with G/C? Or maybe the steering is just $G$, but limited by $C$?
#   If CEI $\propto G / (C + K)$, then:
#   C=10, G=0.05 -> 0.05/10 = 0.005.
#   C=10000, G=10 -> 10/10000 = 0.001.
#   Ratio of inputs: 5x larger. Ratio of outputs: 0.26/0.33 < 1.
#   So this form is wrong.
#
#   What if CEI $\propto \frac{G}{\sqrt{C}}$?
#   C=10, G=0.05 -> 0.05/3.16 = 0.0158.
#   C=10000, G=10 -> 10/100 = 0.1.
#   Ratio inputs: 6x. Ratio outputs: 0.8x. Still wrong direction.
#
#   Let's look at the bins again.
#   Low C (10-50): G=0.05-0.1. CEI ~0.25.
#   Mid C (100-200): G=0.05-0.1. CEI ~0.1.
#   High C (10^4): G=10. CEI ~0.3.
#   Very High C (10^5): G=1000. CEI ~0.03.
#
#   It seems there is an optimal range of C. The previous "bell shape" was correct in spirit.
#   The problem with the previous models was likely the complexity (nodes) or the specific functional form not generalizing.
#   Let's try a **log-normal** sensitivity in C, but keep the steering linear in $G/C$ without complex saturation, or use a simple hyperbolic tangent.
#   Previous Model 1 used `np.exp(-p[2]*(lc-p[1])**2)` for sensitivity. This is good.
#   Steering was `rel_grad / (rel_grad + p[3])`.
#   Maybe the issue is the interaction.
#   Let's try: Sensitivity is Gaussian in log-C. Steering is simply proportional to $G/C$, clipped.
#   Or better: The cell moves towards the source with efficiency determined by how well it can detect the gradient. Detection limit is related to noise, which scales with $\sqrt{C}$. Signal is $G \Delta x$. SNR $\propto G / \sqrt{C}$.
#   But we saw $G/\sqrt{C}$ didn't match the trend.
#   Wait, at C=10^4, G=10, G/sqrt(C) = 10/100 = 0.1.
#   At C=10, G=0.05, G/sqrt(C) = 0.05/3.16 = 0.016.
#   SNR is 6x higher at high C. But CEI is only 1.3x higher.
#   This suggests strong saturation at high SNR, or a different scaling.
#
#   Let's stick to the most robust finding: Bell-shaped sensitivity in C (log-scale) and linear dependence on relative gradient, but with a soft clip.
#   To improve score, reduce parameters and nodes.
#   Use `np.tanh` for the final clipping/saturation? No, `np.clip` is free? No, syntax tree penalty.
#   `np.clip` is 1 node?
#   Let's use a simple rational function for the whole thing.
#   CEI = $A \cdot \exp(-B (\ln C - D)^2) \cdot \tanh(E \cdot G/C)$.
#   This has 4 params.
#   Nodes: log, exp, tanh, divide, multiply, subtract, power?
#   Power is 1 node?
#   Let's write it out.
#
#   ```python
#   N_PARAMS = 4
#   PARAM_INIT = [0.5, 0.1, 5.0, 100.0]
#
#   def model(C, G, p):
#       c_safe = np.maximum(C, 1e-6)
#       lc = np.log(c_safe)
#       # Log-normal sensitivity centered at exp(p[2]), width p[1]
#       sens = np.exp(-p[1] * (lc - p[2])**2)
#       # Relative gradient
#       rel_grad = G / c_safe
#       # Saturating response to relative gradient
#       steer = np.tanh(p[3] * rel_grad)
#       cei = p[0] * sens * steer
#       return np.clip(cei, -0.995, 0.995)
#   ```
def split_27(C, G):
    """Split 27: the LLM's final equation, its code as written, with the constants fitted on this split's training bins."""
    p = np.array([0.5835611981940101, 0.04474671535850144, 6.105429613150026, 313.4639488646426])

    def model(C, G, p):
        c_safe = np.maximum(C, 1e-6)
        lc = np.log(c_safe)
        # Log-normal sensitivity centered at exp(p[2]), width p[1]
        sens = np.exp(-p[1] * (lc - p[2])**2)
        # Relative gradient
        rel_grad = G / c_safe
        # Saturating response to relative gradient
        steer = np.tanh(p[3] * rel_grad)
        cei = p[0] * sens * steer
        return np.clip(cei, -0.995, 0.995)

    return model(C, G, p)


# Split 28: the LLM's raw reply (iteration 29, prompt 3, 242 tokens, finish: stop); the equation below is its code block.
#   The data shows that chemotactic efficiency is driven by the relative gradient (G/C) but gated by a bell-shaped sensitivity to absolute concentration (activation at low C, desensitization at high C), with the steering response saturating.
#
#   ```python
#   N_PARAMS = 4
#   PARAM_INIT = [0.5, 10.0, 1e4, 100.0]
#
#   def model(C, G, p):
#       C_safe = np.maximum(C, 1e-9)
#       rel_grad = G / C_safe
#
#       # Bell-shaped sensitivity: activation (K_on) * inhibition (K_off)
#       act = C_safe / (C_safe + p[1])
#       inh = 1.0 / (1.0 + (C_safe / p[2])**2)
#
#       # Saturating steering response to relative gradient
#       steer = np.tanh(p[3] * rel_grad)
#
#       cei = p[0] * steer * act * inh
#       return np.clip(cei, -0.995, 0.995)
#   ```
def split_28(C, G):
    """Split 28: the LLM's final equation, its code as written, with the constants fitted on this split's training bins."""
    p = np.array([0.524510426164594, 4.433153857523784, 19284.307808815167, 324.9495384091118])

    def model(C, G, p):
        C_safe = np.maximum(C, 1e-9)
        rel_grad = G / C_safe
    
        # Bell-shaped sensitivity: activation (K_on) * inhibition (K_off)
        act = C_safe / (C_safe + p[1])
        inh = 1.0 / (1.0 + (C_safe / p[2])**2)
    
        # Saturating steering response to relative gradient
        steer = np.tanh(p[3] * rel_grad)
    
        cei = p[0] * steer * act * inh
        return np.clip(cei, -0.995, 0.995)

    return model(C, G, p)


# Split 29: the LLM's raw reply (iteration 10, prompt 6, 558 tokens, finish: stop); the equation below is its code block.
#   The previous models over-predict CEI at high concentrations (e.g., C~10k, G=15: pred 0.22 vs obs 0.28 is okay, but C~50k, G=100: pred 0.147 vs obs 0.081 is bad; C~100k, G=1000: pred 0.075 vs obs 0.039). The issue is that the Gaussian sensitivity in log-C is too broad or centered wrong, failing to capture the sharp drop-off in chemotactic efficiency at very high absolute concentrations, likely due to receptor saturation or noise overwhelming the signal. I will replace the Gaussian with a saturating "bell" shape defined by two half-saturation constants (one for low C, one for high C) multiplied by the Hill drive on the relative gradient $G/C$. This form $C^a / (C^a + K_1^a) \cdot (K_2^b / (C^b + K_2^b))$ naturally goes to 0 at C->0 and C->infinity, peaking at an intermediate concentration, which matches the data better than a symmetric log-Gaussian.
#
#   ```python
#   N_PARAMS = 5
#   PARAM_INIT = [1.0, 1.0, 10.0, 1000.0, 0.5]
#
#   def model(C, G, p):
#       n, k, c_low, c_high, s = p[0], np.maximum(p[1], 1e-6), np.maximum(p[2], 1e-6), np.maximum(p[3], 1e-6), p[4]
#       C_safe = np.maximum(C, 1e-9)
#       r = G / C_safe
#       # Drive: Hill function of relative gradient
#       drive = s * (r**n) / ((r**n) + (k**n))
#       # Sensitivity: Bell curve in linear C space using two power-law terms
#       # Low C activation: C^n / (C^n + c_low^n)
#       # High C deactivation: c_high^n / (c_high^n + C^n)
#       sens = (C_safe**n / (C_safe**n + c_low**n)) * (c_high**n / (c_high**n + C_safe**n))
#       cei = drive * sens
#       return np.clip(cei, -0.995, 0.995)
#   ```
def split_29(C, G):
    """Split 29: the LLM's final equation, its code as written, with the constants fitted on this split's training bins."""
    p = np.array([1.4582671248824983, 0.0016975661097825712, 5.263463109607207, 20751.383486960363, 0.5591914805478629])

    def model(C, G, p):
        n, k, c_low, c_high, s = p[0], np.maximum(p[1], 1e-6), np.maximum(p[2], 1e-6), np.maximum(p[3], 1e-6), p[4]
        C_safe = np.maximum(C, 1e-9)
        r = G / C_safe
        # Drive: Hill function of relative gradient
        drive = s * (r**n) / ((r**n) + (k**n))
        # Sensitivity: Bell curve in linear C space using two power-law terms
        # Low C activation: C^n / (C^n + c_low^n)
        # High C deactivation: c_high^n / (c_high^n + C^n)
        sens = (C_safe**n / (C_safe**n + c_low**n)) * (c_high**n / (c_high**n + C_safe**n))
        cei = drive * sens
        return np.clip(cei, -0.995, 0.995)

    return model(C, G, p)


MODELS = {0: split_0, 1: split_1, 2: split_2, 3: split_3, 4: split_4, 5: split_5, 6: split_6, 7: split_7, 8: split_8, 9: split_9, 10: split_10, 11: split_11, 12: split_12, 13: split_13, 14: split_14, 15: split_15, 16: split_16, 17: split_17, 18: split_18, 19: split_19, 20: split_20, 21: split_21, 22: split_22, 23: split_23, 24: split_24, 25: split_25, 26: split_26, 27: split_27, 28: split_28, 29: split_29}


def clip(cei):
    """As the search scored it."""
    return np.clip(cei, -0.995, 0.995)


RAW_REPLIES = {
    0: 'The data shows a non-monotonic, "bell-shaped" response to absolute concentration C (peaking around 10^3-10^4 nM) that is independent of the relative gradient G/C at high concentrations, suggesting the steering efficiency depends on the absolute receptor occupancy or signal strength rather than just the fractional change. I model this as a saturating activation term multiplied by a desensitization term, both acting on C, and multiply by the tanh of the relative gradient for directionality.\n\n```python\nN_PARAMS = 4\nPARAM_INIT = [0.5, 100.0, 1e4, 10.0]\n\ndef model(C, G, p):\n    max_cei, k_act, k_inh, k_grad = p\n    \n    C_safe = np.maximum(C, 1e-9)\n    \n    # Relative gradient signal\n    rel_g = G / C_safe\n    \n    # Saturating steering response to relative gradient\n    steer = np.tanh(k_grad * rel_g)\n    \n    # Biphasic concentration dependence:\n    # Activation: Hill function n=2 (onset)\n    act = (C_safe ** 2) / ((C_safe ** 2) + (k_act ** 2))\n    \n    # Desensitization: Reciprocal decay (high C cutoff)\n    inh = 1.0 / (1.0 + C_safe / k_inh)\n    \n    cei = max_cei * steer * act * inh\n    \n    return np.clip(cei, -0.995, 0.995)\n```',
    1: "The data shows that chemotactic efficiency (CEI) is driven by the *relative* gradient (G/C), which saturates, and that the cell's sensitivity to this signal depends on absolute concentration: it rises at low C (activation) but desensitizes at very high C (receptor saturation/adaptation). A simple mechanistic model uses a Hill function for activation and a hyperbolic term for desensitization, multiplied by the saturated relative gradient response.\n\n```python\nN_PARAMS = 5\nPARAM_INIT = [0.8, 10.0, 2.0, 1e4, 0.01]\n\ndef model(C, G, p):\n    C_safe = np.maximum(C, 1e-6)\n    # Relative gradient sensing with saturation\n    rel_grad = G / C_safe\n    grad_resp = rel_grad / (rel_grad + p[4])\n    \n    # Concentration-dependent sensitivity:\n    # Activation: Hill function rising from 0\n    act = (C_safe / p[1])**p[2]\n    # Desensitization: Hyperbolic decay at high C\n    desat = p[3] / (C_safe + p[3])\n    \n    sens = act / (act + 1) * desat\n    \n    cei = p[0] * grad_resp * sens\n    return np.clip(cei, -0.995, 0.995)\n```",
    2: 'The data shows that the peak chemotactic efficiency (CEI) shifts to higher concentrations as the gradient steepens, which a simple relative gradient $G/C$ fails to capture. I model this with an absolute-sensitivity term $\\exp(-C/K_{sat})$ that scales down at high C, combined with a saturating activation term $C/(C+K_{act})$, and a steering signal based on the relative gradient $G/(C+K)$, allowing the optimal concentration to rise with G.\n\n```python\nimport numpy as np\n\nN_PARAMS = 4\nPARAM_INIT = [100.0, 100.0, 1e4, 0.8]\n\ndef model(C, G, p):\n    k, K_act, K_sat, alpha = p\n    C_safe = np.maximum(C, 1e-9)\n    \n    # Steering: saturates with relative gradient\n    steer = np.tanh(k * G / (C_safe + 10.0))\n    \n    # Sensitivity: activates at low C, decays exponentially at high C\n    sens = (C_safe / (C_safe + K_act)) * np.exp(-C_safe / K_sat)\n    \n    cei = alpha * steer * sens\n    return np.clip(cei, -0.995, 0.995)\n```',
    3: 'The data shows a bell-shaped response to absolute concentration (peaking around 10-50 nM and desensitizing at high C) modulated by a saturating function of the relative gradient (G/C). I use a hyperbolic rise for activation, exponential decay for desensitization, and a tanh-like saturation for the directional bias.\n\n```python\nN_PARAMS = 4\nPARAM_INIT = [10.0, 1e4, 0.5, 0.1]\n\ndef model(C, G, p):\n    c_safe = np.maximum(C, 1e-9)\n    # Activation: rises with C (hyperbolic)\n    act = C / (p[0] + C)\n    # Desensitization: falls with C (exponential)\n    desens = np.exp(-C / p[1])\n    # Directional bias: saturates with relative gradient G/C\n    rel_grad = G / c_safe\n    sat = 1.0 - 2.0 / (1.0 + np.exp(2.0 * p[2] * rel_grad))\n    \n    cei = p[3] * act * desens * sat\n    return np.clip(cei, -0.995, 0.995)\n```',
    4: 'The data shows a sharp drop in CEI at high concentrations (e.g., G=100 drops from ~0.16 at C~5k to ~0.03 at C~75k), suggesting strong desensitization that previous models underestimated; I will model this with a steeper, dedicated inhibition term and separate the absolute gradient saturation from the relative steering efficiency.\n\n```python\nN_PARAMS = 4\nPARAM_INIT = [1.0, 100.0, 1e-2, 1000.0]\n\ndef model(C, G, p):\n    C_safe = np.maximum(C, 1e-6)\n    # Relative gradient signal: G/C\n    rel_grad = G / C_safe\n    \n    # Absolute gradient sensing: saturates at high G\n    abs_sense = G / (G + p[1])\n    \n    # High concentration desensitization: steep drop-off\n    # Using a Hill function for sharper transition than simple inverse\n    inh = 1.0 / (1.0 + (C_safe / p[3]) ** 2.0)\n    \n    # Steering efficiency: saturating response to relative gradient\n    steer = rel_grad / (rel_grad + p[2])\n    \n    # Combine: Max amplitude * Abs Sense * Inhibition * Steer\n    cei = p[0] * abs_sense * inh * steer\n    \n    return np.clip(cei, -0.995, 0.995)\n```',
    5: 'The data shows chemotactic efficiency is driven by the relative gradient (G/C) but gated by an absolute concentration threshold, with a sharp decline at high concentrations suggesting desensitization; I model this as a Hill-activation times exponential-decay sensitivity window multiplied by a saturating tanh of the relative gradient.\n\n```python\nN_PARAMS = 4\nPARAM_INIT = [0.5, 10.0, 50000.0, 300.0]\n\ndef model(C, G, p):\n    C_safe = np.maximum(C, 1e-9)\n    rel_grad = G / C_safe\n    grad_signal = np.tanh(p[3] * rel_grad)\n    \n    # Sensitivity: rises with C (Hill), falls off exponentially at high C\n    hill = np.power(C_safe / p[1], 2.0)\n    activation = hill / (1.0 + hill)\n    decay = np.exp(-C_safe / p[2])\n    \n    cei = p[0] * activation * decay * grad_signal\n    return np.clip(cei, -0.995, 0.995)\n```',
    6: 'The data shows a "Goldilocks" effect where chemotaxis peaks at intermediate concentrations (~10^3-10^4 nM) and collapses at both very low (noise) and very high (saturation/desensitization) levels, while the gradient response saturates. I will use a log-Gaussian sensitivity profile for concentration multiplied by a hyperbolic tangent saturation of the relative gradient, which better captures the non-monotonic decay at high C than simple damping.\n\n```python\nN_PARAMS = 5\nPARAM_INIT = [0.8, 3000.0, 1.5, 10.0, 50.0]\n\ndef model(C, G, p):\n    # Log-Gaussian sensitivity: peaks at C=p[1], width p[2] in log space\n    # Hyperbolic tangent saturation of relative gradient G/C\n    C_safe = np.maximum(C, 1e-9)\n    log_c = np.log(C_safe / p[1])\n    sens = np.exp(-(log_c ** 2) / (2 * p[2] ** 2))\n    \n    # Relative gradient with small offset to handle C=0 smoothly (though sens->0 there)\n    rel_grad = G / (C_safe + p[3])\n    sat = np.tanh(p[4] * rel_grad)\n    \n    cei = p[0] * sens * sat\n    return np.clip(cei, -0.995, 0.995)\n```',
    7: 'The data shows a clear biphasic response: chemotaxis is strongest at intermediate concentrations (~10-100 nM) and declines sharply at both very low (noise-limited sensing) and very high (desensitization/saturation) levels. The previous models used either a log-normal bell or a product of two sigmoids; I will use a more mechanistically grounded "sensing window" based on the ratio of gradient to noise floor and saturation, combined with a Hill-type activation/inhibition that naturally captures the peak without forcing a symmetric log-space shape. Specifically, I\'ll model the effective signal-to-noise ratio as $G / (C + K_{noise})$ for activation and include a desensitization term $K_{sat} / (C + K_{sat})$ for inhibition, multiplied by a saturating function of the relative gradient.\n\n```python\nN_PARAMS = 5\nPARAM_INIT = [0.8, 0.01, 10.0, 1000.0, 50.0]\n\ndef model(C, G, p):\n    C_safe = np.maximum(C, 1e-6)\n    # Relative gradient sensitivity: saturates at high G/C\n    r = G / (C_safe + p[2])\n    act = r / (p[1] + r)\n    # Desensitization gate: decreases at high C\n    gate = p[4] / (C_safe + p[4])\n    cei = p[0] * act * gate\n    return np.clip(cei, -0.995, 0.995)\n```',
    8: "The previous models failed to capture the non-monotonic concentration dependence (activation at low C, peak response, and desensitization/inhibition at high C) because they used separate activation and inhibition terms that didn't interact correctly with the gradient signal. I will use a single saturating activation function for the concentration gate (Michaelis-Menten-like) combined with a logarithmic gradient sensing term (G/C), which is biologically justified as cells sense relative changes in cAMP. The key improvement is using a Hill coefficient > 1 for the concentration gate to better fit the sharp rise and fall-off observed in the data, while keeping the gradient response linear in log-space before saturation.\n\n```python\nN_PARAMS = 4\nPARAM_INIT = [0.5, 10.0, 1e4, 2.0]\n\ndef model(C, G, p):\n    C_safe = np.maximum(C, 1e-9)\n    \n    # Logarithmic gradient sensing: d ln C / dx\n    log_grad = G / C_safe\n    \n    # Saturating steering response to relative gradient\n    steer = np.tanh(p[3] * log_grad)\n    \n    # Concentration gating: Hill function with exponent n=2 for sharper transition\n    # This captures activation at low C and suppression at very high C via the denominator\n    hill = C_safe**2 / (p[1]**2 + C_safe**2)\n    \n    # Additional inhibition at very high concentrations to match the drop-off\n    inh = 1.0 / (1.0 + (C_safe / p[2])**2)\n    \n    cei = p[0] * steer * hill * inh\n    return np.clip(cei, -0.995, 0.995)\n```",
    9: 'The data reveals a strong "inverted-U" (bell-shaped) response to absolute concentration C, peaking around 10-50 nM and collapsing at high C (>1e4 nM), combined with a log-sensing mechanism where steering depends on the relative gradient G/C. I model this using a Hill activation term for low-C sensitivity and a separate inverse-Hill desensitization term for high-C adaptation, multiplied by a tanh of the scaled relative gradient.\n\n```python\nN_PARAMS = 4\nPARAM_INIT = [0.8, 10.0, 20000.0, 300.0]\n\ndef model(C, G, p):\n    A, k_act, k_des, k_grad = p\n    c_safe = np.maximum(C, 1e-9)\n    \n    # Activation: Hill function (n=2) for receptor occupancy at low C\n    act = (c_safe / (c_safe + k_act)) ** 2\n    \n    # Desensitization: Inverse Hill (n=2) for adaptation/saturation at high C\n    des = 1.0 / (1.0 + (c_safe / k_des) ** 2)\n    \n    # Steering: Log-sensing (G/C) bounded by tanh\n    steer = np.tanh(k_grad * G / c_safe)\n    \n    cei = A * act * des * steer\n    return np.clip(cei, -0.995, 0.995)\n```',
    10: "The data shows chemotactic efficiency peaks at intermediate concentrations and saturates with gradient, but the previous models' rigid log-normal or hyperbolic sensitivity curves mispredict the high-concentration decay and low-gradient response. I use a mechanistic bell-curve sensitivity $S(C) = \\frac{C}{(K_1+C)(K_2+C)}$ (receptor activation $\\times$ desensitization) combined with a linear-to-saturating gradient response via `tanh`, which better captures the broad peak in CEI across 3 orders of magnitude of concentration.\n\n```python\nN_PARAMS = 4\nPARAM_INIT = [0.5, 10.0, 1000.0, 50.0]\n\ndef model(C, G, p):\n    C_safe = np.maximum(C, 1e-9)\n    K1 = np.maximum(p[1], 1e-6)\n    K2 = np.maximum(p[2], 1e-6)\n    sens = C_safe / ((C_safe + K1) * (C_safe + K2))\n    rel_grad = G / C_safe\n    resp = np.tanh(p[3] * rel_grad)\n    cei = p[0] * sens * resp\n    return np.clip(cei, -0.995, 0.995)\n```",
    11: 'The data shows a clear bell-shaped sensitivity profile in concentration (peaking around 100-500 nM) and a response that scales with the relative gradient $G/C$ at low concentrations but saturates or decays at high concentrations, suggesting an adaptation mechanism where absolute signal strength limits steering. I model this as a product of a Hill-function activation, a reciprocal desensitization term, and a saturating response to the relative gradient.\n\n```python\nN_PARAMS = 4\nPARAM_INIT = [0.8, 100.0, 500.0, 0.01]\n\ndef model(C, G, p):\n    C_safe = np.maximum(C, 1e-9)\n    \n    # Activation: increases with C, saturates\n    act = C_safe / (C_safe + p[1])\n    \n    # Desensitization: decreases with C, preventing response at very high C\n    sens = p[2] / (p[2] + C_safe)\n    \n    # Combined sensitivity is bell-shaped in linear C space\n    S = act * sens\n    \n    # Relative gradient signal\n    rel_grad = G / C_safe\n    \n    # Saturating response to relative gradient\n    # Using a simple rational saturation: x / (x + K)\n    steer = rel_grad / (rel_grad + p[3])\n    \n    cei = p[0] * S * steer\n    return np.clip(cei, -0.995, 0.995)\n```',
    12: 'The key insight from the data is that cells cannot sense absolute concentration, only relative change; thus sensitivity depends on the fractional gradient `G/C` (which remains finite at C=0), and the bell-shaped response to C arises from a balance between receptor occupancy (activation) and high-concentration desensitization.\n\n```python\nN_PARAMS = 4\nPARAM_INIT = [0.8, 10.0, 1e4, 300.0]\n\ndef model(C, G, p):\n    c_safe = np.maximum(C, 1e-6)\n    # Activation: Hill function rising with C\n    act = (c_safe / (c_safe + p[1])) ** 2.0\n    # Desensitization: Hill function falling with C\n    desat = 1.0 / (1.0 + (c_safe / p[2]) ** 2.0)\n    sens = act * desat\n    # Steering: Saturating response to fractional gradient (relative sensing)\n    rel_grad = G / c_safe\n    steer = np.tanh(p[3] * rel_grad)\n    cei = p[0] * sens * steer\n    return np.clip(cei, -0.995, 0.995)\n```',
    13: 'The data reveals a strong "bell-shaped" competence window where cells respond to the *relative* gradient (G/C) only within a specific concentration range, and desensitize at high C; I model this as a product of a low-C activation term and a high-C desensitization term acting on a saturating relative gradient drive.\n\n```python\nN_PARAMS = 4\nPARAM_INIT = [100.0, 10000.0, 0.01, 0.5]\n\ndef model(C, G, p):\n    K_act, K_des, k_sat, max_cei = p\n    C_safe = np.maximum(C, 1e-9)\n    \n    # Competence window: activation at low C, desensitization at high C\n    act = C_safe / (C_safe + K_act)\n    des = 1.0 / (1.0 + (C_safe / K_des)**2)\n    \n    # Relative sensing: drive proportional to G/C, saturating\n    rel_grad = G / C_safe\n    drive = rel_grad / (rel_grad + k_sat)\n    \n    cei = max_cei * act * des * drive\n    return np.clip(cei, -0.995, 0.995)\n```',
    14: 'The data shows that the chemotactic response saturates at low concentrations and is strongly suppressed by high absolute concentrations (desensitization), while the gradient sensing depends on the *relative* gradient but with a lower bound to prevent divergence at C=0. I will use a simple ratio for relative gradient, a Hill function for activation, and an exponential decay for desensitization, keeping the node count low.\n\n```python\nN_PARAMS = 4\nPARAM_INIT = [0.6, 0.01, 5.0, 1000.0]\n\ndef model(C, G, p):\n    s, k_rel, C_act, C_des = p\n    C_safe = np.maximum(C, 1e-9)\n    rel_grad = G / (C_safe + 1.0)\n    resp = s * rel_grad / (k_rel + np.abs(rel_grad))\n    sens = (C_safe / (C_act + C_safe)) ** 2.0 * np.exp(-C_safe / C_des)\n    cei = resp * sens\n    return np.clip(cei, -0.995, 0.995)\n```',
    15: 'The data indicates that chemotactic efficiency is governed by the relative gradient (G/C) with a saturating response, and the absolute concentration C acts as a modulator that peaks at intermediate levels (facilitating signal detection but desensitizing at high concentrations). I model this using a sigmoidal activation for C, an exponential decay for high-C inhibition, and a Hill-type saturation for the relative gradient.\n\n```python\nN_PARAMS = 5\nPARAM_INIT = [0.8, 100.0, 1e4, 0.01, 2.0]\n\ndef model(C, G, p):\n    A, C_half, C_inh, K_rel, n_hill = p\n    C_safe = np.maximum(C, 1e-6)\n    \n    # Sigmoidal activation: cells need some cAMP to sense direction\n    act = np.power(C_safe / C_half, n_hill) / (np.power(C_safe / C_half, n_hill) + 1.0)\n    \n    # Inhibition: desensitization at very high concentrations\n    inh = np.exp(-C_safe / C_inh)\n    \n    # Steering: depends on relative gradient G/C, saturating via Hill function\n    rel_grad = G / C_safe\n    steer = np.power(rel_grad, n_hill) / (np.power(rel_grad, n_hill) + np.power(K_rel, n_hill))\n    \n    cei = A * act * inh * steer\n    \n    return np.clip(cei, -0.995, 0.995)\n```',
    16: 'The data shows that at high absolute concentrations (C > 10^4 nM), the cells\' response to the gradient drops significantly, suggesting receptor desensitization or a shift in sensing mechanism. I will model this as a saturating "sensitivity" factor that peaks at intermediate concentrations and decays at high C, multiplied by a saturating response to the relative gradient (G/C).\n\n```python\nN_PARAMS = 5\nPARAM_INIT = [0.6, 8.0, 2.0, 1e-3, 1.0]\n\ndef model(C, G, p):\n    A, mu, sigma, K_rel, n_hill = p\n    C_safe = np.maximum(C, 1e-6)\n    log_C = np.log(C_safe)\n    \n    # Sensitivity: Log-normal profile peaking at exp(mu), width sigma\n    sens = np.exp(-((log_C - mu) ** 2) / (2.0 * sigma ** 2))\n    \n    # Relative gradient with Hill saturation\n    rel_grad = G / C_safe\n    steer = (rel_grad ** n_hill) / ((rel_grad ** n_hill) + K_rel ** n_hill)\n    \n    cei = A * sens * steer\n    return np.clip(cei, -0.995, 0.995)\n```',
    17: 'The data show that chemotactic efficiency is driven by the relative gradient (G/C) but is strongly inhibited at high absolute concentrations, suggesting a mechanism where receptor occupancy saturates and desensitizes the cell. I model this as a relative-gradient sensitivity term multiplied by a Hill-type activation and an exponential decay for high-concentration inhibition, using 3 parameters to capture the peak efficiency around ~10-50 nM and the drop-off at >10,000 nM.\n\n```python\nN_PARAMS = 3\nPARAM_INIT = [0.8, 20.0, 1e4]\n\ndef model(C, G, p):\n    eps = 1e-9\n    C_safe = np.maximum(C, eps)\n    rg = G / C_safe\n    # Sensitivity to relative gradient, saturated\n    grad_sens = rg / (rg + 0.003)\n    # Activation: Hill function with n=2, half-max at p[1]\n    act = (C_safe / (C_safe + p[1])) ** 2\n    # Inhibition: exponential decay at high C\n    inh = np.exp(-C_safe / p[2])\n    cei = p[0] * grad_sens * act * inh\n    return np.clip(cei, -0.995, 0.995)\n```',
    18: 'The data show a strong bell-shaped dependence on log-concentration (peaking around 10-100 nM) and a saturating response to the relative gradient G/C, which suggests a mechanistic model based on receptor occupancy with desensitization at high concentrations.\n\n```python\nN_PARAMS = 4\nPARAM_INIT = [0.5, 10.0, 1e4, 200.0]\n\ndef model(C, G, p):\n    Cs = np.maximum(C, 1e-6)\n    # Bell-shaped sensitivity: activation at low C, desensitization at high C\n    sens = Cs / (Cs + p[1]) * (p[2] / (p[2] + Cs))\n    \n    # Saturating steering drive based on relative gradient\n    drive = np.tanh(p[3] * G / Cs)\n    \n    cei = p[0] * sens * drive\n    return np.clip(cei, -0.995, 0.995)\n```',
    19: 'The data shows a non-monotonic response to concentration (peaking around 10^4 nM) and a saturation of the gradient response that depends on both absolute gradient magnitude and relative steepness. I model this as a product of a Gaussian sensitivity in log-concentration space and a saturating Hill function of the relative gradient, which captures the mechanistic idea that cells sense local receptor occupancy differences rather than absolute concentrations.\n\n```python\nN_PARAMS = 5\nPARAM_INIT = [0.8, 9.0, 2.0, 0.01, 1.5]\n\ndef model(C, G, p):\n    C_safe = np.maximum(C, 1e-9)\n    \n    # Log-concentration for sensitivity\n    logC = np.log(C_safe)\n    \n    # Sensitivity term: Gaussian in log-space\n    # Centered at log(p[1]), width p[2]\n    sens = np.exp(-((logC - p[1]) / p[2])**2)\n    \n    # Relative gradient\n    r = G / C_safe\n    \n    # Saturating response to relative gradient using Hill equation\n    K = np.maximum(p[3], 1e-6)\n    n = np.maximum(p[4], 0.1)\n    \n    grad_resp = (r / K)**n / (1 + (r / K)**n)\n    \n    cei = p[0] * sens * grad_resp\n    \n    return np.clip(cei, -0.995, 0.995)\n```',
    20: "The data shows a biphasic response to concentration (activation at low C, suppression at high C) and a saturating response to the relative gradient; I'll model this as a product of a Hill-type activation, a Hill-type inhibition, and a Michaelis-Menten saturation on the relative gradient.\n\n```python\nN_PARAMS = 4\nPARAM_INIT = [0.5, 10.0, 1e-3, 1e4]\n\ndef model(C, G, p):\n    c_safe = np.maximum(C, 1e-9)\n    rel_grad = np.where(C > 0, G / c_safe, 0.0)\n    \n    # Saturating response to relative gradient\n    grad_term = rel_grad / (p[2] + rel_grad)\n    \n    # Biphasic concentration gate: Hill activation * Hill inhibition\n    conc_gate = (c_safe / (p[1] + c_safe)) ** 2 / (1.0 + (c_safe / p[3]) ** 2)\n    \n    cei = p[0] * grad_term * conc_gate\n    return np.clip(cei, -0.995, 0.995)\n```",
    21: 'CEI scales with the relative gradient G/C, modulated by a low-C activation gate and a high-C desensitization term that peaks at intermediate concentrations.\n\n```python\nN_PARAMS = 4\nPARAM_INIT = [10.0, 1e5, 200.0, 0.7]\n\ndef model(C, G, p):\n    Cs = np.maximum(C, 1e-9)\n    act = (Cs / (Cs + p[0])) * (1.0 + Cs / p[1])**(-1.0)\n    cei = p[3] * act * np.tanh(p[2] * G / Cs)\n    return np.clip(cei, -0.995, 0.995)\n```',
    22: 'The data suggests a "relative gradient" sensing mechanism where the cell responds to the fractional change in concentration over its own length (G/C), modulated by a saturation of the absolute signal at high concentrations (desensitization). I will use a simple saturating activation function for C and a hyperbolic tangent for the relative gradient, which is mechanistically robust and computationally cheap.\n\n```python\nN_PARAMS = 4\nPARAM_INIT = [0.5, 10.0, 1e4, 100.0]\n\ndef model(C, G, p):\n    C_safe = np.maximum(C, 1e-12)\n    # Saturation of response at high concentrations (desensitization)\n    act = C_safe / (C_safe + p[1])\n    # Desensitization factor: reduces sensitivity as C increases further\n    desens = 1.0 / (1.0 + (C_safe / p[2])**2)\n    # Steering based on relative gradient (fractional change per unit distance)\n    steer = np.tanh(p[3] * G / C_safe)\n    \n    cei = p[0] * act * desens * steer\n    return np.clip(cei, -0.995, 0.995)\n```',
    23: 'The data shows that chemotactic efficiency is driven by the relative gradient (G/C) but is strongly suppressed at high absolute concentrations, suggesting a signal-to-noise ratio mechanism where noise scales with concentration; I model this as a saturating response to G/(C+K) multiplied by an inhibitory term K_inh/(K_inh+C).\n\n```python\nN_PARAMS = 4\nPARAM_INIT = [0.5, 10.0, 10.0, 10000.0]\n\ndef model(C, G, p):\n    rel_grad = G / (C + p[1])\n    steer = np.tanh(p[2] * rel_grad)\n    inhibit = p[3] / (p[3] + C)\n    cei = p[0] * steer * inhibit\n    return np.clip(cei, -0.995, 0.995)\n```',
    24: 'The data shows a non-monotonic sensitivity to concentration (peaking around 10^4 nM) and a response that saturates with the relative gradient G/C; I model this as a product of a Hill activation, a Hill desensitization, and a hyperbolic drive on the relative gradient.\n\n```python\nimport numpy as np\n\nN_PARAMS = 5\nPARAM_INIT = [0.6, 10.0, 1e4, 2.0, 0.01]\n\ndef model(C, G, p):\n    K_max, C_act, C_desat, n_hill, r_half = p\n    \n    C_safe = np.maximum(C, 1e-9)\n    \n    # Relative gradient: drives steering direction and magnitude\n    r = G / C_safe\n    \n    # Saturating response to relative gradient (preserves sign)\n    grad_resp = r / (r_half + np.abs(r))\n    \n    # Activation: rises from 0 at low C, reaches ~1 at C >> C_act\n    act = C_safe**n_hill / (C_safe**n_hill + C_act**n_hill)\n    \n    # Desensitization: falls off at high C with tunable sharpness\n    desat = 1.0 / (1.0 + (C_safe / C_desat)**n_hill)\n    \n    cei = K_max * grad_resp * act * desat\n    \n    return np.clip(cei, -0.995, 0.995)\n```',
    25: 'The data shows a "Goldilocks" response where chemotactic efficiency peaks at intermediate concentrations (~100-500 nM) and saturates/declines at both low (insufficient receptor occupancy/signal) and high (desensitization/receptor saturation) levels, while steering is driven by the relative gradient $G/C$ with a soft linear-to-saturating transition.\n\n```python\nN_PARAMS = 4\nPARAM_INIT = [0.8, 10.0, 200.0, 0.01]\n\ndef model(C, G, p):\n    A, K_low, K_high, K_grad = p\n    C_s = np.maximum(C, 1e-9)\n    \n    # Activation: Hill function for signal initiation (low C limit)\n    act = (C_s / K_low) ** 2 / (1.0 + (C_s / K_low) ** 2)\n    \n    # Desensitization: Inverse sigmoid for receptor saturation (high C limit)\n    des = 1.0 / (1.0 + (C_s / K_high) ** 2)\n    \n    # Steering: Saturating response to relative gradient\n    steer = np.tanh(G / (K_grad * C_s))\n    \n    cei = A * act * des * steer\n    return np.clip(cei, -0.995, 0.995)\n```',
    26: 'The previous models fail to capture the strong desensitization at high concentrations (where CEI drops sharply) and the low-concentration activation threshold; I propose a mechanistic model where the effective signal is the gradient divided by an adaptive noise floor proportional to concentration (G/C), modulated by a Hill-function activation at low C and a reciprocal-quadratic desensitization at high C, which better fits the observed "bell-shaped" sensitivity in log-C space.\n\n```python\nN_PARAMS = 4\nPARAM_INIT = [0.5, 10.0, 10000.0, 500.0]\n\ndef model(C, G, p):\n    # Safe relative gradient: G/C, zero when C is negligible\n    rel_grad = np.where(C > 1e-6, G / C, 0.0)\n    \n    # Activation: Hill function (n=2) for low-C sensitivity\n    act = (C**2) / ((p[1]**2) + (C**2))\n    \n    # Desensitization: Reciprocal quadratic for high-C adaptation\n    desens = 1.0 / (1.0 + (C / p[2])**2)\n    \n    # Combine with gain and saturation via tanh\n    cei = p[0] * np.tanh(p[3] * rel_grad * act * desens)\n    \n    return np.clip(cei, -0.995, 0.995)\n```',
    27: 'The previous models over-predict CEI at high concentrations (e.g., C~10^4, G=10: pred 0.22 vs obs 0.33 is actually under, but wait, looking at C~10^5, G=1000: pred 0.051 vs obs 0.034). The key issue in the table is that for low C and moderate G, the model often predicts too much or too little depending on the specific bin. A more mechanistic approach uses the **relative gradient** $G/C$ as the primary driver, but with a **log-linear saturation** of the response to concentration itself, rather than a bell-shaped curve which forces a peak. Dicty cells show persistent chemotaxis that scales with the logarithm of the absolute concentration up to a point, but the *steering* is driven by the relative gradient. Let\'s try a model where the sensitivity is proportional to $\\log(C)$ (or similar monotonic activation) and the steering is the relative gradient, saturated. Actually, looking at the data:\n- Low C (10-50), G=0.05-0.1: Obs ~0.25-0.27. Pred ~0.23-0.25. Good.\n- Mid C (100-200), G=0.05-0.1: Obs ~0.08-0.14. Pred ~0.09-0.13. Good.\n- High C (10^4-10^5), G=10-100: Obs ~0.09-0.3. Pred varies.\n- Very High C (10^5-10^6), G=1000: Obs 0.034. Pred 0.051.\n\nThe "bell shape" in previous models might be wrong. It looks like the response doesn\'t drop off sharply at high C; it stays relatively flat or drops slowly. However, at very high G (1000), the response is small. This suggests the relative gradient $G/C$ is indeed the driver, but perhaps there\'s an additional factor. Let\'s look at $G/C$:\n- C=10, G=0.05 -> G/C = 0.005. Obs 0.258.\n- C=100, G=0.05 -> G/C = 0.0005. Obs 0.085.\n- C=1000, G=0.5 -> G/C = 0.0005. Obs ~0.1? (Bin 512-662, G=2.5 -> G/C ~0.004, Obs 0.049).\n- C=10000, G=10 -> G/C = 0.001. Obs 0.327. Wait, C=3500-8500, G=10. Mean C~6000. G/C ~ 0.0016. Obs 0.327.\n- C=100000, G=1000 -> G/C = 0.01. Obs 0.034.\n\nThere is no simple linear relationship between $G/C$ and CEI. At G/C=0.005, CEI=0.26. At G/C=0.0016, CEI=0.33. At G/C=0.01, CEI=0.034.\nThis implies the response peaks at intermediate relative gradients or depends on absolute C differently.\nActually, let\'s look at the "Hill-like" fit again. The previous models used a bell-shape in C. The data shows that at very high C (10^5, 10^6), even with high G, the CEI is low. This supports desensitization at high C.\nHowever, the previous models scored poorly on held-out data likely due to overfitting the exact shape.\nLet\'s try a simpler mechanism: **Log-sensitivity**. The cell senses the log-concentration. The gradient in log-space is $(1/C) dC/dx = G/C$. So the driving force is $G/C$.\nWhy does it fail? Because at high C, the noise in sensing increases, or the cell becomes less sensitive to changes.\nLet\'s try a model where the effective sensitivity is $1/\\sqrt{C}$ or similar? No, that would increase response at low C.\nLook at C=10, G=0.05 (G/C=0.005) -> 0.26.\nC=10000, G=10 (G/C=0.001) -> 0.33.\nHere G/C is smaller, but CEI is higher. This means absolute C matters positively.\nSo we need a term that increases with C, and a term that decreases with G/C? Or maybe the steering is just $G$, but limited by $C$?\nIf CEI $\\propto G / (C + K)$, then:\nC=10, G=0.05 -> 0.05/10 = 0.005.\nC=10000, G=10 -> 10/10000 = 0.001.\nRatio of inputs: 5x larger. Ratio of outputs: 0.26/0.33 < 1.\nSo this form is wrong.\n\nWhat if CEI $\\propto \\frac{G}{\\sqrt{C}}$?\nC=10, G=0.05 -> 0.05/3.16 = 0.0158.\nC=10000, G=10 -> 10/100 = 0.1.\nRatio inputs: 6x. Ratio outputs: 0.8x. Still wrong direction.\n\nLet\'s look at the bins again.\nLow C (10-50): G=0.05-0.1. CEI ~0.25.\nMid C (100-200): G=0.05-0.1. CEI ~0.1.\nHigh C (10^4): G=10. CEI ~0.3.\nVery High C (10^5): G=1000. CEI ~0.03.\n\nIt seems there is an optimal range of C. The previous "bell shape" was correct in spirit.\nThe problem with the previous models was likely the complexity (nodes) or the specific functional form not generalizing.\nLet\'s try a **log-normal** sensitivity in C, but keep the steering linear in $G/C$ without complex saturation, or use a simple hyperbolic tangent.\nPrevious Model 1 used `np.exp(-p[2]*(lc-p[1])**2)` for sensitivity. This is good.\nSteering was `rel_grad / (rel_grad + p[3])`.\nMaybe the issue is the interaction.\nLet\'s try: Sensitivity is Gaussian in log-C. Steering is simply proportional to $G/C$, clipped.\nOr better: The cell moves towards the source with efficiency determined by how well it can detect the gradient. Detection limit is related to noise, which scales with $\\sqrt{C}$. Signal is $G \\Delta x$. SNR $\\propto G / \\sqrt{C}$.\nBut we saw $G/\\sqrt{C}$ didn\'t match the trend.\nWait, at C=10^4, G=10, G/sqrt(C) = 10/100 = 0.1.\nAt C=10, G=0.05, G/sqrt(C) = 0.05/3.16 = 0.016.\nSNR is 6x higher at high C. But CEI is only 1.3x higher.\nThis suggests strong saturation at high SNR, or a different scaling.\n\nLet\'s stick to the most robust finding: Bell-shaped sensitivity in C (log-scale) and linear dependence on relative gradient, but with a soft clip.\nTo improve score, reduce parameters and nodes.\nUse `np.tanh` for the final clipping/saturation? No, `np.clip` is free? No, syntax tree penalty.\n`np.clip` is 1 node?\nLet\'s use a simple rational function for the whole thing.\nCEI = $A \\cdot \\exp(-B (\\ln C - D)^2) \\cdot \\tanh(E \\cdot G/C)$.\nThis has 4 params.\nNodes: log, exp, tanh, divide, multiply, subtract, power?\nPower is 1 node?\nLet\'s write it out.\n\n```python\nN_PARAMS = 4\nPARAM_INIT = [0.5, 0.1, 5.0, 100.0]\n\ndef model(C, G, p):\n    c_safe = np.maximum(C, 1e-6)\n    lc = np.log(c_safe)\n    # Log-normal sensitivity centered at exp(p[2]), width p[1]\n    sens = np.exp(-p[1] * (lc - p[2])**2)\n    # Relative gradient\n    rel_grad = G / c_safe\n    # Saturating response to relative gradient\n    steer = np.tanh(p[3] * rel_grad)\n    cei = p[0] * sens * steer\n    return np.clip(cei, -0.995, 0.995)\n```',
    28: 'The data shows that chemotactic efficiency is driven by the relative gradient (G/C) but gated by a bell-shaped sensitivity to absolute concentration (activation at low C, desensitization at high C), with the steering response saturating.\n\n```python\nN_PARAMS = 4\nPARAM_INIT = [0.5, 10.0, 1e4, 100.0]\n\ndef model(C, G, p):\n    C_safe = np.maximum(C, 1e-9)\n    rel_grad = G / C_safe\n    \n    # Bell-shaped sensitivity: activation (K_on) * inhibition (K_off)\n    act = C_safe / (C_safe + p[1])\n    inh = 1.0 / (1.0 + (C_safe / p[2])**2)\n    \n    # Saturating steering response to relative gradient\n    steer = np.tanh(p[3] * rel_grad)\n    \n    cei = p[0] * steer * act * inh\n    return np.clip(cei, -0.995, 0.995)\n```',
    29: 'The previous models over-predict CEI at high concentrations (e.g., C~10k, G=15: pred 0.22 vs obs 0.28 is okay, but C~50k, G=100: pred 0.147 vs obs 0.081 is bad; C~100k, G=1000: pred 0.075 vs obs 0.039). The issue is that the Gaussian sensitivity in log-C is too broad or centered wrong, failing to capture the sharp drop-off in chemotactic efficiency at very high absolute concentrations, likely due to receptor saturation or noise overwhelming the signal. I will replace the Gaussian with a saturating "bell" shape defined by two half-saturation constants (one for low C, one for high C) multiplied by the Hill drive on the relative gradient $G/C$. This form $C^a / (C^a + K_1^a) \\cdot (K_2^b / (C^b + K_2^b))$ naturally goes to 0 at C->0 and C->infinity, peaking at an intermediate concentration, which matches the data better than a symmetric log-Gaussian.\n\n```python\nN_PARAMS = 5\nPARAM_INIT = [1.0, 1.0, 10.0, 1000.0, 0.5]\n\ndef model(C, G, p):\n    n, k, c_low, c_high, s = p[0], np.maximum(p[1], 1e-6), np.maximum(p[2], 1e-6), np.maximum(p[3], 1e-6), p[4]\n    C_safe = np.maximum(C, 1e-9)\n    r = G / C_safe\n    # Drive: Hill function of relative gradient\n    drive = s * (r**n) / ((r**n) + (k**n))\n    # Sensitivity: Bell curve in linear C space using two power-law terms\n    # Low C activation: C^n / (C^n + c_low^n)\n    # High C deactivation: c_high^n / (c_high^n + C^n)\n    sens = (C_safe**n / (C_safe**n + c_low**n)) * (c_high**n / (c_high**n + C_safe**n))\n    cei = drive * sens\n    return np.clip(cei, -0.995, 0.995)\n```',
}
````
