## Supplemental file 1 for "Understanding chemotaxis through AI-guided equation discovery from quantitative experimental data": S2_pysr_cei.py

```
"""S2 Table as Python: PySR equations for CEI.

split_<r>(C, G) gives the predicted CEI of split r (30 splits: 0-29); C is the concentration in nM, G the
gradient in nM/um, both NumPy arrays (or numbers). Each function holds the program exactly as it was written,
called with its fitted constants p.
The search scored every prediction clipped to [-0.995, 0.995]; clip() below does the same.
"""
import math

import numpy as np


def split_0(C, G):
    """Split 0: the PySR's final equation, its code as written, with the constants fitted on this split's training bins."""
    p = np.array([0.004198647868684486, 0.066390668414892, 1.3566276991513444, 2.5216996960965053e-09])

    # PySR retracked30_cei_x1 on split 0 (rows in /home/dver/Documents/chemoeqmaster/chemoeqprimitive/data_retracked30, bins weighted equal): best hall-of-fame program by val score
    # score 0.091870 (val gain 0.092920 minus penalty), train gain 0.081794 bits/bin
    # 4 parameters, 65 syntax-tree nodes (chemoeq count)
    # equation (constants fitted on train): cei = G/((G + G + 0.066390668414892)/1.3566276991513444 + (C*C*C*2.5216996960965053e-9 + C + G*G + G*G)*0.004198647868684486)


    def model(C, G, p):
        return G/(p[0]*(C**3*p[3] + C + 2*G*G) + (2*G + p[1])/p[2])

    return model(C, G, p)


def split_1(C, G):
    """Split 1: the PySR's final equation, its code as written, with the constants fitted on this split's training bins."""
    p = np.array([0.7145585804257891, 15.377810610835496, 242.0712997539756, 65.1626000599666])

    # PySR retracked30_cei_x1 on split 1 (rows in /home/dver/Documents/chemoeqmaster/chemoeqprimitive/data_retracked30, bins weighted equal): best hall-of-fame program by val score
    # score 0.077014 (val gain 0.078414 minus penalty), train gain 0.093771 bits/bin
    # 4 parameters, 100 syntax-tree nodes (chemoeq count)
    # equation (constants fitted on train): cei = tanh(G/(G + (C + C*C*C*C/(242.0712997539756*65.1626000599666*65.1626000599666*65.1626000599666*65.1626000599666*65.1626000599666*(G - 1*0.7145585804257891)) + G*(G + G + 65.1626000599666) + 15.377810610835496)/242.0712997539756))


    def model(C, G, p):
        return np.tanh(G/(G + (C**4/(p[2]*p[3]**5*(G - p[0])) + C + G*(2*G + p[3]) + p[1])/p[2]))

    return model(C, G, p)


def split_2(C, G):
    """Split 2: the PySR's final equation, its code as written, with the constants fitted on this split's training bins."""
    p = np.array([229.64159376691674, 34.60284678491285])

    # PySR retracked30_cei_x1 on split 2 (rows in /home/dver/Documents/chemoeqmaster/chemoeqprimitive/data_retracked30, bins weighted equal): best hall-of-fame program by val score
    # score 0.069195 (val gain 0.070055 minus penalty), train gain 0.087012 bits/bin
    # 2 parameters, 66 syntax-tree nodes (chemoeq count)
    # equation (constants fitted on train): cei = tanh(G/(G + (C + G*(C/34.60284678491285 + G) + 34.60284678491285)/229.64159376691674))


    def model(C, G, p):
        return np.tanh(G/(G + (C + G*(C/p[1] + G) + p[1])/p[0]))

    return model(C, G, p)


def split_3(C, G):
    """Split 3: the PySR's final equation, its code as written, with the constants fitted on this split's training bins."""
    p = np.array([0.007547207650616241, 0.16508084085152755, 2.860530262906112e-09])

    # PySR retracked30_cei_x1 on split 3 (rows in /home/dver/Documents/chemoeqmaster/chemoeqprimitive/data_retracked30, bins weighted equal): best hall-of-fame program by val score
    # score 0.076239 (val gain 0.077459 minus penalty), train gain 0.080440 bits/bin
    # 3 parameters, 92 syntax-tree nodes (chemoeq count)
    # equation (constants fitted on train): cei = (G + G)/((C/(G/0.16508084085152755 - exp(0.16508084085152755)) + G + G - 1*0.16508084085152755)*C*2.860530262906112e-9*C + C*0.007547207650616241 + G + G + G + 0.16508084085152755)


    def model(C, G, p):
        return (G + G)/(C**2*p[2]*(C/(G/p[1] - np.exp(p[1])) + 2*G - p[1]) + C*p[0] + 3*G + p[1])

    return model(C, G, p)


def split_4(C, G):
    """Split 4: the PySR's final equation, its code as written, with the constants fitted on this split's training bins."""
    p = np.array([-0.4908059292539917, 0.13007039882891275, 1.311545196174863, 156.38298556833746, 18.103289873181343, 2.857910782734125, 97.2443099541715])

    # PySR retracked30_cei_x1 on split 4 (rows in /home/dver/Documents/chemoeqmaster/chemoeqprimitive/data_retracked30, bins weighted equal): best hall-of-fame program by val score
    # score 0.098725 (val gain 0.100565 minus penalty), train gain 0.088437 bits/bin
    # 7 parameters, 114 syntax-tree nodes (chemoeq count)
    # equation (constants fitted on train): cei = G*2.857910782734125/(G + G + G + G + (C*C/(156.38298556833746*97.2443099541715) + C + G*(G + G - 0.4908059292539917) + 0.13007039882891275 + 2.857910782734125 + 18.103289873181343 + 1.311545196174863/(G + G - 0.4908059292539917))/97.2443099541715)


    def model(C, G, p):
        return G*p[5]/(4*G + (C**2/(p[3]*p[6]) + C + G*(2*G + p[0]) + p[1] + p[2]/(2*G + p[0]) + p[4] + p[5])/p[6])

    return model(C, G, p)


def split_5(C, G):
    """Split 5: the PySR's final equation, its code as written, with the constants fitted on this split's training bins."""
    p = np.array([187.23495936649664, 22.12787807359437, 231.3580818913046, 26.909224224220786, 74.47621752703135])

    # PySR retracked30_cei_x1 on split 5 (rows in /home/dver/Documents/chemoeqmaster/chemoeqprimitive/data_retracked30, bins weighted equal): best hall-of-fame program by val score
    # score 0.103748 (val gain 0.105188 minus penalty), train gain 0.072281 bits/bin
    # 5 parameters, 94 syntax-tree nodes (chemoeq count)
    # equation (constants fitted on train): cei = tanh(G/(G + (C + G*(G + G + G + 26.909224224220786) + (-C*G + C*C/187.23495936649664)/74.47621752703135 + 22.12787807359437)/231.3580818913046))


    def model(C, G, p):
        return np.tanh(G/(G + (C + G*(3*G + p[3]) + p[1] + (C**2/p[0] - C*G)/p[4])/p[2]))

    return model(C, G, p)


def split_6(C, G):
    """Split 6: the PySR's final equation, its code as written, with the constants fitted on this split's training bins."""
    p = np.array([0.0035266964247870737, 0.09864551583383799, 0.6728481907385301, 7.392164174458172e-05])

    # PySR retracked30_cei_x1 on split 6 (rows in /home/dver/Documents/chemoeqmaster/chemoeqprimitive/data_retracked30, bins weighted equal): best hall-of-fame program by val score
    # score 0.073713 (val gain 0.074873 minus penalty), train gain 0.098644 bits/bin
    # 4 parameters, 76 syntax-tree nodes (chemoeq count)
    # equation (constants fitted on train): cei = G/(G/0.6728481907385301 + ((C + G + G*G + G)*C*7.392164174458172e-5 + C + G*G)*0.0035266964247870737 + 0.09864551583383799)


    def model(C, G, p):
        return G/(G/p[2] + p[0]*(C*p[3]*(C + G + G*G + G) + C + G*G) + p[1])

    return model(C, G, p)


def split_7(C, G):
    """Split 7: the PySR's final equation, its code as written, with the constants fitted on this split's training bins."""
    p = np.array([-0.004332284405799373, 13.895666317805494, 190.20052905985366, 3.402858083022304e-07])

    # PySR retracked30_cei_x1 on split 7 (rows in /home/dver/Documents/chemoeqmaster/chemoeqprimitive/data_retracked30, bins weighted equal): best hall-of-fame program by val score
    # score 0.095354 (val gain 0.096384 minus penalty), train gain 0.076604 bits/bin
    # 4 parameters, 63 syntax-tree nodes (chemoeq count)
    # equation (constants fitted on train): cei = G*190.20052905985366/(C - G/(-0.004332284405799373) + (G + G)*(C*C*3.402858083022304e-7 + G) + 13.895666317805494)


    def model(C, G, p):
        return G*p[2]/(C - G/p[0] + p[1] + (G + G)*(C**2*p[3] + G))

    return model(C, G, p)


def split_8(C, G):
    """Split 8: the PySR's final equation, its code as written, with the constants fitted on this split's training bins."""
    p = np.array([-18.967427093570475, 0.026820820450212106, 0.5279429492273837, 350.6543978891317])

    # PySR retracked30_cei_x1 on split 8 (rows in /home/dver/Documents/chemoeqmaster/chemoeqprimitive/data_retracked30, bins weighted equal): best hall-of-fame program by val score
    # score 0.110417 (val gain 0.111507 minus penalty), train gain 0.075848 bits/bin
    # 4 parameters, 69 syntax-tree nodes (chemoeq count)
    # equation (constants fitted on train): cei = -G + G - 0.5279429492273837*tanh(G*350.6543978891317/(-0.026820820450212106*C*G - C - 18.967427093570475))


    def model(C, G, p):
        return -p[2]*np.tanh(G*p[3]/(-C*G*p[1] - C + p[0]))

    return model(C, G, p)


def split_9(C, G):
    """Split 9: the PySR's final equation, its code as written, with the constants fitted on this split's training bins."""
    p = np.array([-0.24507224595584318, 0.0043326158191500245, 0.07172995185529875, 2.938604787162209e-09])

    # PySR retracked30_cei_x1 on split 9 (rows in /home/dver/Documents/chemoeqmaster/chemoeqprimitive/data_retracked30, bins weighted equal): best hall-of-fame program by val score
    # score 0.080066 (val gain 0.081466 minus penalty), train gain 0.094128 bits/bin
    # 4 parameters, 100 syntax-tree nodes (chemoeq count)
    # equation (constants fitted on train): cei = tanh(G/(G + (C*C*C*2.938604787162209e-9 + C + G*(G + G + G) + G + (G + G)/(G - 0.24507224595584318))*0.0043326158191500245 + 0.07172995185529875))


    def model(C, G, p):
        return np.tanh(G/(G + p[1]*(C**3*p[3] + C + G*(G + G + G) + G + (G + G)/(G + p[0])) + p[2]))

    return model(C, G, p)


def split_10(C, G):
    """Split 10: the PySR's final equation, its code as written, with the constants fitted on this split's training bins."""
    p = np.array([0.0024273516189023243, 0.0900589384988301, 0.5090931396889883, 5.704514067667577e-05])

    # PySR retracked30_cei_x1 on split 10 (rows in /home/dver/Documents/chemoeqmaster/chemoeqprimitive/data_retracked30, bins weighted equal): best hall-of-fame program by val score
    # score 0.079012 (val gain 0.080182 minus penalty), train gain 0.083849 bits/bin
    # 4 parameters, 77 syntax-tree nodes (chemoeq count)
    # equation (constants fitted on train): cei = tanh(G/((C*5.704514067667577e-5*(C - G) + C + G*G)*0.0024273516189023243 + 0.0900589384988301))*0.5090931396889883


    def model(C, G, p):
        return p[2]*np.tanh(G/(p[0]*(C*p[3]*(C - G) + C + G*G) + p[1]))

    return model(C, G, p)


def split_11(C, G):
    """Split 11: the PySR's final equation, its code as written, with the constants fitted on this split's training bins."""
    p = np.array([0.002081831307936443, 0.0063549664565773255, 0.05682165145906684, 0.2436996344916082, 8.115753398780277e-05])

    # PySR retracked30_cei_x1 on split 11 (rows in /home/dver/Documents/chemoeqmaster/chemoeqprimitive/data_retracked30, bins weighted equal): best hall-of-fame program by val score
    # score 0.084588 (val gain 0.085868 minus penalty), train gain 0.079501 bits/bin
    # 5 parameters, 78 syntax-tree nodes (chemoeq count)
    # equation (constants fitted on train): cei = (G + G)/(((C + G*(8.115753398780277e-5*C*C + G*G)/(G - 1*0.2436996344916082) + (G + 0.05682165145906684)/0.002081831307936443)*0.0063549664565773255))


    def model(C, G, p):
        return (G + G)/(p[1]*(C + G*(C**2*p[4] + G*G)/(G - p[3]) + (G + p[2])/p[0]))

    return model(C, G, p)


def split_12(C, G):
    """Split 12: the PySR's final equation, its code as written, with the constants fitted on this split's training bins."""
    p = np.array([-0.023214781231458367, -0.026837025877942313, 0.01889756515687787, 0.061563838237941954, 0.2535403895754175, 0.4773719083532874, 3.844729437529037e-05, 4.764000212765077, 43.16983459742005, 7.580704054735772e-05])

    # PySR retracked30_cei_x1 on split 12 (rows in /home/dver/Documents/chemoeqmaster/chemoeqprimitive/data_retracked30, bins weighted equal): best hall-of-fame program by val score
    # score 0.092348 (val gain 0.094798 minus penalty), train gain 0.080072 bits/bin
    # 10 parameters, 145 syntax-tree nodes (chemoeq count)
    # equation (constants fitted on train): cei = tanh(-0.023214781231458367 + (G/(C + G - 0.026837025877942313) - 1*3.844729437529037e-5)/(7.580704054735772e-5*(G + 4.764000212765077)))*tanh(G/(0.01889756515687787*0.061563838237941954*(C + C + G/(0.2535403895754175 - G) + 43.16983459742005)))*0.4773719083532874


    def model(C, G, p):
        return p[5]*np.tanh(G/(p[2]*p[3]*(2*C + G/(-G + p[4]) + p[8])))*np.tanh(p[0] + (G/(C + G + p[1]) - p[6])/(p[9]*(G + p[7])))

    return model(C, G, p)


def split_13(C, G):
    """Split 13: the PySR's final equation, its code as written, with the constants fitted on this split's training bins."""
    p = np.array([129.47635479824362, 20.802652636456])

    # PySR retracked30_cei_x1 on split 13 (rows in /home/dver/Documents/chemoeqmaster/chemoeqprimitive/data_retracked30, bins weighted equal): best hall-of-fame program by val score
    # score 0.073577 (val gain 0.074317 minus penalty), train gain 0.090154 bits/bin
    # 2 parameters, 54 syntax-tree nodes (chemoeq count)
    # equation (constants fitted on train): cei = (G + G)/(G + G + G + (C*C/(129.47635479824362*129.47635479824362) + C + 20.802652636456)/129.47635479824362)


    def model(C, G, p):
        return (G + G)/(3*G + (C**2/p[0]**2 + C + p[1])/p[0])

    return model(C, G, p)


def split_14(C, G):
    """Split 14: the PySR's final equation, its code as written, with the constants fitted on this split's training bins."""
    p = np.array([-5.001474993782, -5.8011636613221755, 0.0018935531417561017, 0.0028605537553433496, 0.003691674826336769, 0.006578100614223292, 0.2791772120154989])

    # PySR retracked30_cei_x1 on split 14 (rows in /home/dver/Documents/chemoeqmaster/chemoeqprimitive/data_retracked30, bins weighted equal): best hall-of-fame program by val score
    # score 0.101140 (val gain 0.103110 minus penalty), train gain 0.087332 bits/bin
    # 7 parameters, 127 syntax-tree nodes (chemoeq count)
    # equation (constants fitted on train): cei = tanh(G/(0.003691674826336769*(C + C/(((G/0.003691674826336769 - 5.8011636613221755)/(0.003691674826336769*0.006578100614223292*(C*C + 0.0018935531417561017)))) + G*G + G*G + G/0.0028605537553433496 - 5.001474993782/(G - 1*0.2791772120154989))))


    def model(C, G, p):
        return np.tanh(G/(p[4]*(C*p[4]*p[5]*(C*C + p[2])/(G/p[4] + p[1]) + C + 2*G*G + G/p[3] + p[0]/(G - p[6]))))

    return model(C, G, p)


def split_15(C, G):
    """Split 15: the PySR's final equation, its code as written, with the constants fitted on this split's training bins."""
    p = np.array([0.004027776720341711, 0.09232666160992598, 0.24790569511934246, 1.0911195313293502e-09, 18.771899822632687])

    # PySR retracked30_cei_x1 on split 15 (rows in /home/dver/Documents/chemoeqmaster/chemoeqprimitive/data_retracked30, bins weighted equal): best hall-of-fame program by val score
    # score 0.083643 (val gain 0.085213 minus penalty), train gain 0.093915 bits/bin
    # 5 parameters, 107 syntax-tree nodes (chemoeq count)
    # equation (constants fitted on train): cei = tanh(G/(G + (C*C*(C + C + C)*1.0911195313293502e-9 + C + G/(G - 1*0.24790569511934246) + (G + 18.771899822632687)*(G + G))*0.004027776720341711 + 0.09232666160992598))


    def model(C, G, p):
        return np.tanh(G/(G + p[0]*(C**2*p[3]*(C + C + C) + C + G/(G - p[2]) + (G + G)*(G + p[4])) + p[1]))

    return model(C, G, p)


def split_16(C, G):
    """Split 16: the PySR's final equation, its code as written, with the constants fitted on this split's training bins."""
    p = np.array([0.0066668044323320705, 0.1489751141155311, 0.5081331124237477, 3.8515124861403016e-05])

    # PySR retracked30_cei_x1 on split 16 (rows in /home/dver/Documents/chemoeqmaster/chemoeqprimitive/data_retracked30, bins weighted equal): best hall-of-fame program by val score
    # score 0.083231 (val gain 0.084151 minus penalty), train gain 0.089568 bits/bin
    # 4 parameters, 52 syntax-tree nodes (chemoeq count)
    # equation (constants fitted on train): cei = G/(G + (C*3.8515124861403016e-5 + 0.5081331124237477)*(C*0.0066668044323320705 + G + 0.1489751141155311))


    def model(C, G, p):
        return G/(G + (C*p[3] + p[2])*(C*p[0] + G + p[1]))

    return model(C, G, p)


def split_17(C, G):
    """Split 17: the PySR's final equation, its code as written, with the constants fitted on this split's training bins."""
    p = np.array([0.14766601266446447, 14.688326127336389, 16.068640520545948, 16.123069269543322, 29.435449477854004, 29.435449478424758])

    # PySR retracked30_cei_x1 on split 17 (rows in /home/dver/Documents/chemoeqmaster/chemoeqprimitive/data_retracked30, bins weighted equal): best hall-of-fame program by val score
    # score 0.094870 (val gain 0.096450 minus penalty), train gain 0.079943 bits/bin
    # 6 parameters, 98 syntax-tree nodes (chemoeq count)
    # equation (constants fitted on train): cei = tanh(G/(G + (G + (C*C/(14.688326127336389*29.435449477854004*29.435449478424758) + C + G*(G + G))/16.12306926954332)/16.068640520545948 + 0.14766601266446447))


    def model(C, G, p):
        return np.tanh(G/(G + p[0] + (G + (C**2/(p[1]*p[4]*p[5]) + C + G*(G + G))/p[3])/p[2]))

    return model(C, G, p)


def split_18(C, G):
    """Split 18: the PySR's final equation, its code as written, with the constants fitted on this split's training bins."""
    p = np.array([214.136451009178, 22.10706213455689, 261.5397176577735])

    # PySR retracked30_cei_x1 on split 18 (rows in /home/dver/Documents/chemoeqmaster/chemoeqprimitive/data_retracked30, bins weighted equal): best hall-of-fame program by val score
    # score 0.064720 (val gain 0.066030 minus penalty), train gain 0.095480 bits/bin
    # 3 parameters, 101 syntax-tree nodes (chemoeq count)
    # equation (constants fitted on train): cei = tanh(G/(G + (C*C*C/(214.136451009178*22.10706213455689*261.5397176577735*261.5397176577735) + C + (G + 22.10706213455689)*(G + G + G) + 22.10706213455689)/261.5397176577735))


    def model(C, G, p):
        return np.tanh(G/(G + (C**3/(p[0]*p[1]*p[2]**2) + C + p[1] + (G + p[1])*(G + G + G))/p[2]))

    return model(C, G, p)


def split_19(C, G):
    """Split 19: the PySR's final equation, its code as written, with the constants fitted on this split's training bins."""
    p = np.array([12.078470487965376, 13.443967466638872, 19.338025359013027, 26.66766726923219, 9.46556508127308])

    # PySR retracked30_cei_x1 on split 19 (rows in /home/dver/Documents/chemoeqmaster/chemoeqprimitive/data_retracked30, bins weighted equal): best hall-of-fame program by val score
    # score 0.103404 (val gain 0.104854 minus penalty), train gain 0.073434 bits/bin
    # 5 parameters, 95 syntax-tree nodes (chemoeq count)
    # equation (constants fitted on train): cei = (G + G)/(C*(C/(12.078470487965376*19.338025359013027) + G)/(12.078470487965376*19.338025359013027*26.66766726923219) + G + G + G + (C + 19.338025359013027)/(13.443967466638872*(G + 9.46556508127308)))


    def model(C, G, p):
        return (G + G)/(C*(C/(p[0]*p[2]) + G)/(p[0]*p[2]*p[3]) + 3*G + (C + p[2])/(p[1]*(G + p[4])))

    return model(C, G, p)


def split_20(C, G):
    """Split 20: the PySR's final equation, its code as written, with the constants fitted on this split's training bins."""
    p = np.array([-0.5328565697077948, 43.49879730617017, 7.292675090137428e-05])

    # PySR retracked30_cei_x1 on split 20 (rows in /home/dver/Documents/chemoeqmaster/chemoeqprimitive/data_retracked30, bins weighted equal): best hall-of-fame program by val score
    # score 0.070481 (val gain 0.071601 minus penalty), train gain 0.095718 bits/bin
    # 3 parameters, 82 syntax-tree nodes (chemoeq count)
    # equation (constants fitted on train): cei = tanh(C*G/(((G + 43.49879730617017)*(C*(-C + G) - (C + C + C + C + C + 43.49879730617017))*7.292675090137428e-5)))*(-0.5328565697077948)


    def model(C, G, p):
        return p[0]*np.tanh(C*G/(p[2]*(G + p[1])*(C*(-C + G) - 5*C - p[1])))

    return model(C, G, p)


def split_21(C, G):
    """Split 21: the PySR's final equation, its code as written, with the constants fitted on this split's training bins."""
    p = np.array([-0.05179745015379829, -5.326524715307346, 0.009558487172326234, 0.01006562811078149])

    # PySR retracked30_cei_x1 on split 21 (rows in /home/dver/Documents/chemoeqmaster/chemoeqprimitive/data_retracked30, bins weighted equal): best hall-of-fame program by val score
    # score 0.087075 (val gain 0.089105 minus penalty), train gain 0.080693 bits/bin
    # 4 parameters, 163 syntax-tree nodes (chemoeq count)
    # equation (constants fitted on train): cei = tanh((G + G)/((0.009558487172326234 + (G + G)/(C - 1*0.009558487172326234))*(C + G + G*G/(G/(0.01006562811078149*(C - 1*(-5.326524715307346))) - 0.05179745015379829) + G/(G - 1*0.009558487172326234) + 0.01006562811078149 + (G + G + G)/(0.01006562811078149*(C*G*G*G - 1*(-5.326524715307346))))))


    def model(C, G, p):
        return np.tanh((G + G)/((p[2] + (G + G)/(C - p[2]))*(C + G**2/(G/(p[3]*(C - p[1])) + p[0]) + G + G/(G - p[2]) + p[3] + (G + G + G)/(p[3]*(C*G*G*G - p[1])))))

    return model(C, G, p)


def split_22(C, G):
    """Split 22: the PySR's final equation, its code as written, with the constants fitted on this split's training bins."""
    p = np.array([-0.7158119359842786, -0.7267814644791284, -55.45032867185757, 1.430054015248366, 1.7366511333144925, 77.41569135862638])

    # PySR retracked30_cei_x1 on split 22 (rows in /home/dver/Documents/chemoeqmaster/chemoeqprimitive/data_retracked30, bins weighted equal): best hall-of-fame program by val score
    # score 0.098529 (val gain 0.100149 minus penalty), train gain 0.087363 bits/bin
    # 6 parameters, 102 syntax-tree nodes (chemoeq count)
    # equation (constants fitted on train): cei = tanh(G*77.41569135862638/(C + G*G + (C - 55.45032867185757/(C + 1.430054015248366))*(-0.7158119359842786) + (G + G)/(G + G + G - 0.7267814644791284)))/1.7366511333144925


    def model(C, G, p):
        return np.tanh(G*p[5]/(C + G*G + p[0]*(C + p[2]/(C + p[3])) + (G + G)/(3*G + p[1])))/p[4]

    return model(C, G, p)


def split_23(C, G):
    """Split 23: the PySR's final equation, its code as written, with the constants fitted on this split's training bins."""
    p = np.array([0.0030982340349518787, 0.5463344008769666, 1.6661964179144882e-06, 20.739180759710887])

    # PySR retracked30_cei_x1 on split 23 (rows in /home/dver/Documents/chemoeqmaster/chemoeqprimitive/data_retracked30, bins weighted equal): best hall-of-fame program by val score
    # score 0.092735 (val gain 0.093965 minus penalty), train gain 0.086275 bits/bin
    # 4 parameters, 83 syntax-tree nodes (chemoeq count)
    # equation (constants fitted on train): cei = 0.5463344008769666*tanh((G*G + G/0.0030982340349518787)/(C + G*(1.6661964179144882e-6*C*C + G + G) + 20.739180759710887))


    def model(C, G, p):
        return p[1]*np.tanh((G*G + G/p[0])/(C + G*(C**2*p[2] + 2*G) + p[3]))

    return model(C, G, p)


def split_24(C, G):
    """Split 24: the PySR's final equation, its code as written, with the constants fitted on this split's training bins."""
    p = np.array([0.003730814910159745, 0.06812987800305609, 1.1364559294773595, 3.213773610016328e-09])

    # PySR retracked30_cei_x1 on split 24 (rows in /home/dver/Documents/chemoeqmaster/chemoeqprimitive/data_retracked30, bins weighted equal): best hall-of-fame program by val score
    # score 0.078157 (val gain 0.079317 minus penalty), train gain 0.086707 bits/bin
    # 4 parameters, 76 syntax-tree nodes (chemoeq count)
    # equation (constants fitted on train): cei = tanh(G/(G + (C*C*3.213773610016328e-9*C + C + G*G)*0.003730814910159745 + 0.06812987800305609))/1.1364559294773595


    def model(C, G, p):
        return np.tanh(G/(G + p[0]*(C**3*p[3] + C + G*G) + p[1]))/p[2]

    return model(C, G, p)


def split_25(C, G):
    """Split 25: the PySR's final equation, its code as written, with the constants fitted on this split's training bins."""
    p = np.array([-3.842039982540161, -327.6409250743649, -365.98184976681085, 0.0039971032167089035, 0.12394123249425357, 0.2920328807189921, 0.29251632204106026, 1.8636153885539941])

    # PySR retracked30_cei_x1 on split 25 (rows in /home/dver/Documents/chemoeqmaster/chemoeqprimitive/data_retracked30, bins weighted equal): best hall-of-fame program by val score
    # score 0.089694 (val gain 0.091564 minus penalty), train gain 0.072657 bits/bin
    # 8 parameters, 107 syntax-tree nodes (chemoeq count)
    # equation (constants fitted on train): cei = tanh(G*(C*0.0039971032167089035 - 327.6409250743649)/(C*G/((-365.98184976681085/(G*0.12394123249425357 + 0.29251632204106026))) - C - 3.842039982540161/(0.2920328807189921 - G)))/1.8636153885539941


    def model(C, G, p):
        return np.tanh(G*(C*p[3] + p[1])/(C*G*(G*p[4] + p[6])/p[2] - C + p[0]/(-G + p[5])))/p[7]

    return model(C, G, p)


def split_26(C, G):
    """Split 26: the PySR's final equation, its code as written, with the constants fitted on this split's training bins."""
    p = np.array([-0.22874555318259074, 0.0035030403293103488, 0.1039209703835826, 9.456936667310607e-08])

    # PySR retracked30_cei_x1 on split 26 (rows in /home/dver/Documents/chemoeqmaster/chemoeqprimitive/data_retracked30, bins weighted equal): best hall-of-fame program by val score
    # score 0.077525 (val gain 0.079155 minus penalty), train gain 0.092999 bits/bin
    # 4 parameters, 123 syntax-tree nodes (chemoeq count)
    # equation (constants fitted on train): cei = tanh(G/(G + (C + C*C*9.456936667310607e-8*C/(G - 0.22874555318259074) + (G + (G + G + G + G)/(G - 0.22874555318259074))*(G + G + G + G + G))*0.0035030403293103488 + 0.1039209703835826))


    def model(C, G, p):
        return np.tanh(G/(G + p[1]*(C**3*p[3]/(G + p[0]) + C + (G + (G + G + G + G)/(G + p[0]))*(G + G + G + G + G)) + p[2]))

    return model(C, G, p)


def split_27(C, G):
    """Split 27: the PySR's final equation, its code as written, with the constants fitted on this split's training bins."""
    p = np.array([0.002760894607723624, 0.0627032145170507, 1.4542455330025645, 3.385833193134158e-09])

    # PySR retracked30_cei_x1 on split 27 (rows in /home/dver/Documents/chemoeqmaster/chemoeqprimitive/data_retracked30, bins weighted equal): best hall-of-fame program by val score
    # score 0.098242 (val gain 0.099272 minus penalty), train gain 0.082344 bits/bin
    # 4 parameters, 63 syntax-tree nodes (chemoeq count)
    # equation (constants fitted on train): cei = G/(1.4542455330025645*(G + (C*C*C*3.385833193134158e-9 + C + G*(G + G))*0.002760894607723624 + 0.0627032145170507))


    def model(C, G, p):
        return G/(p[2]*(G + p[0]*(C**3*p[3] + C + G*(G + G)) + p[1]))

    return model(C, G, p)


def split_28(C, G):
    """Split 28: the PySR's final equation, its code as written, with the constants fitted on this split's training bins."""
    p = np.array([-0.003613464807491136, 0.003901742013660199, 0.004699562455427434, 0.015181623509731592, 0.07204525746516412, 0.2523656074370233, 1.3535407642865949])

    # PySR retracked30_cei_x1 on split 28 (rows in /home/dver/Documents/chemoeqmaster/chemoeqprimitive/data_retracked30, bins weighted equal): best hall-of-fame program by val score
    # score 0.084270 (val gain 0.086520 minus penalty), train gain 0.084500 bits/bin
    # 7 parameters, 155 syntax-tree nodes (chemoeq count)
    # equation (constants fitted on train): cei = tanh(G/(G + ((0.015181623509731592*C + (G + G)/(0.2523656074370233 - G))*C*0.004699562455427434 + C + G*(G + G))*0.003901742013660199 + 0.07204525746516412 + (G + G + G)*(G + G + G + G)/(C - G - (G + G + 1.3535407642865949)))) - 0.003613464807491136


    def model(C, G, p):
        return p[0] + np.tanh(G/(G + p[1]*(C*p[2]*(C*p[3] + (G + G)/(-G + p[5])) + C + G*(G + G)) + p[4] + (G + G + G)*(G + G + G + G)/(C - 3*G - p[6])))

    return model(C, G, p)


def split_29(C, G):
    """Split 29: the PySR's final equation, its code as written, with the constants fitted on this split's training bins."""
    p = np.array([-0.23747359052569028, -7.133096486447528e-07, 0.005474430920953616])

    # PySR retracked30_cei_x1 on split 29 (rows in /home/dver/Documents/chemoeqmaster/chemoeqprimitive/data_retracked30, bins weighted equal): best hall-of-fame program by val score
    # score 0.121638 (val gain 0.122848 minus penalty), train gain 0.073972 bits/bin
    # 3 parameters, 91 syntax-tree nodes (chemoeq count)
    # equation (constants fitted on train): cei = (G + G)/(C*0.005474430920953616 + G + G + G - (-7.133096486447528e-7)*(C*(C + C/(G - 0.23747359052569028)) + G*G*G*(G + G + G)) - 1*(-0.23747359052569028))


    def model(C, G, p):
        return (G + G)/(C*p[2] + 3*G - p[0] - p[1]*(C*(C + C/(G + p[0])) + G*G*G*(G + G + G)))

    return model(C, G, p)


MODELS = {0: split_0, 1: split_1, 2: split_2, 3: split_3, 4: split_4, 5: split_5, 6: split_6, 7: split_7, 8: split_8, 9: split_9, 10: split_10, 11: split_11, 12: split_12, 13: split_13, 14: split_14, 15: split_15, 16: split_16, 17: split_17, 18: split_18, 19: split_19, 20: split_20, 21: split_21, 22: split_22, 23: split_23, 24: split_24, 25: split_25, 26: split_26, 27: split_27, 28: split_28, 29: split_29}


def clip(cei):
    """As the search scored it."""
    return np.clip(cei, -0.995, 0.995)
```
