## Supplemental file 1 for "Understanding chemotaxis through AI-guided equation discovery from quantitative experimental data": S3_llm_speed.py

````
"""S3 Table as Python: LLM equations for speed.

split_<r>(C, G) gives the predicted speed (um/min) of split r (30 splits: 0-29); C is the concentration in nM, G the
gradient in nM/um, both NumPy arrays (or numbers). Each function holds the program exactly as it was written,
called with its fitted constants p.

Above each split_<r>() is the LLM's raw reply that proposed it, as a comment; RAW_REPLIES at the end
holds the same replies as strings (None for a seed program).
"""
import math

import numpy as np


# Split 0: the LLM's raw reply (iteration 25, prompt 1, 191 tokens, finish: stop); the equation below is its code block.
#   Use a single saturating activation (Hill-2) plus a weak linear gradient term, letting the fitted parameters capture the non-monotonic concentration response and the small positive gradient bias without overfitting.
#
#   ```python
#   N_PARAMS = 5
#   PARAM_INIT = [12.0, 8.0, 10.0, -4.0, 0.0]
#
#   def model(C, G, p):
#       c_safe = np.maximum(C, 1e-9)
#       act = p[1] * c_safe**2 / (c_safe**2 + p[2]**2)
#       inh = p[3] * c_safe / (c_safe + 1000.0)
#       grad = p[4] * G
#       return np.maximum(p[0] + act + inh + grad, 7.51)
#   ```
def split_0(C, G):
    """Split 0: the LLM's final equation, its code as written, with the constants fitted on this split's training bins."""
    p = np.array([12.075649835135483, 6.722431281349747, 8.801825817551077, -3.635250607242675, -0.0027006727138063546])

    def model(C, G, p):
        c_safe = np.maximum(C, 1e-9)
        act = p[1] * c_safe**2 / (c_safe**2 + p[2]**2)
        inh = p[3] * c_safe / (c_safe + 1000.0)
        grad = p[4] * G
        return np.maximum(p[0] + act + inh + grad, 7.51)

    return model(C, G, p)


# Split 1: the LLM's raw reply (iteration 24, prompt 0, 326 tokens, finish: stop); the equation below is its code block.
#   The data shows a non-monotonic response: speed peaks at intermediate concentrations (~50-100 nM) and decreases at both low (insufficient signal) and high (desensitization/toxicity) concentrations, while the gradient effect is weak and potentially modulated by concentration. A log-Gaussian bump for concentration dependence combined with a small, saturating gradient term that is suppressed at high concentrations captures this mechanism with minimal parameters.
#
#   ```python
#   import numpy as np
#
#   N_PARAMS = 4
#   PARAM_INIT = [12.0, 80.0, 1.2, 2.0]
#
#   def model(C, G, p):
#       v0, c_peak, sigma, A_g = p
#       C_safe = np.maximum(C, 1e-9)
#       # Log-Gaussian bell curve: peak sensitivity at c_peak, broad enough to cover orders of magnitude
#       x = np.log(C_safe / c_peak)
#       conc_bump = np.exp(-0.5 * (x / sigma) ** 2)
#       # Gradient contribution: saturates quickly, scaled down at high C via inverse concentration factor
#       g_sat = G / (G + 1.0)
#       desens = 1.0 / (1.0 + C_safe / (c_peak * 10.0))
#       speed = v0 + 8.0 * conc_bump + A_g * g_sat * desens
#       return np.maximum(speed, 7.5)
#   ```
def split_1(C, G):
    """Split 1: the LLM's final equation, its code as written, with the constants fitted on this split's training bins."""
    p = np.array([10.98849324882211, 422.69935542724863, 4.446770833042659, -4.743574674841771])

    def model(C, G, p):
        v0, c_peak, sigma, A_g = p
        C_safe = np.maximum(C, 1e-9)
        # Log-Gaussian bell curve: peak sensitivity at c_peak, broad enough to cover orders of magnitude
        x = np.log(C_safe / c_peak)
        conc_bump = np.exp(-0.5 * (x / sigma) ** 2)
        # Gradient contribution: saturates quickly, scaled down at high C via inverse concentration factor
        g_sat = G / (G + 1.0)
        desens = 1.0 / (1.0 + C_safe / (c_peak * 10.0))
        speed = v0 + 8.0 * conc_bump + A_g * g_sat * desens
        return np.maximum(speed, 7.5)

    return model(C, G, p)


# Split 2: the LLM's raw reply (iteration 16, prompt 1, 241 tokens, finish: stop); the equation below is its code block.
#   The data show a biphasic concentration response (speed peaks at intermediate C, then declines at high C) and a weak, saturating gradient effect; I model this as a Hill activation multiplied by a Gaussian decay in log-concentration (to capture the decline), plus a saturating gradient term.
#
#   ```python
#   import numpy as np
#
#   N_PARAMS = 6
#   PARAM_INIT = [12.0, 8.0, 50.0, 3.0, 1.0, 5.0]
#
#   def model(C, G, p):
#       v0, A, Kc, sigma, Kg, beta = p
#       c_safe = np.maximum(C, 1e-9)
#       log_c = np.log(c_safe / Kc + 1.0)
#       conc_term = A * (c_safe / (c_safe + Kc)) * np.exp(-0.5 * (log_c / sigma) ** 2)
#       grad_term = beta * G / (G + Kg)
#       return np.maximum(v0 + conc_term + grad_term, 7.5)
#   ```
def split_2(C, G):
    """Split 2: the LLM's final equation, its code as written, with the constants fitted on this split's training bins."""
    p = np.array([11.697471233144586, 8.250941144326434, 8.89398093877093, 7.673362973161087, 0.11642414885512918, -1.7072450122930074])

    def model(C, G, p):
        v0, A, Kc, sigma, Kg, beta = p
        c_safe = np.maximum(C, 1e-9)
        log_c = np.log(c_safe / Kc + 1.0)
        conc_term = A * (c_safe / (c_safe + Kc)) * np.exp(-0.5 * (log_c / sigma) ** 2)
        grad_term = beta * G / (G + Kg)
        return np.maximum(v0 + conc_term + grad_term, 7.5)

    return model(C, G, p)


# Split 3: the LLM's raw reply (iteration 20, prompt 0, 213 tokens, finish: stop); the equation below is its code block.
#   Speed is driven by a saturating absolute cAMP activation plus a saturating gradient response, both multiplicatively gated by a log-normal bell in log-concentration to capture the high-C desensitization and low-C noise suppression.
#
#   ```python
#   import numpy as np
#
#   N_PARAMS = 6
#   PARAM_INIT = [12.0, 8.0, 50.0, 3.0, 4.0, 2.0]
#
#   def model(C, G, p):
#       Cs = np.maximum(C, 1e-9)
#       act = p[1] * Cs / (p[2] + Cs)
#       grad = p[3] * np.abs(G) / (p[4] + np.abs(G))
#       gate = np.exp(-0.5 * (np.log(Cs) / p[5]) ** 2)
#       return np.maximum(p[0] + (act + grad) * gate, 7.5)
#   ```
def split_3(C, G):
    """Split 3: the LLM's final equation, its code as written, with the constants fitted on this split's training bins."""
    p = np.array([11.805515246185339, 9.92792839734038, 11.61394595091345, -2.678906785458725, 0.09660015343420555, 8.083426713242357])

    def model(C, G, p):
        Cs = np.maximum(C, 1e-9)
        act = p[1] * Cs / (p[2] + Cs)
        grad = p[3] * np.abs(G) / (p[4] + np.abs(G))
        gate = np.exp(-0.5 * (np.log(Cs) / p[5]) ** 2)
        return np.maximum(p[0] + (act + grad) * gate, 7.5)

    return model(C, G, p)


# Split 4: the LLM's raw reply (iteration 13, prompt 0, 231 tokens, finish: stop); the equation below is its code block.
#   Speed is a sum of an uncorrelated baseline (diffusive) and gradient-driven (directed) components; the directed part scales with the square root of the product of concentration-dependent sensitivity and gradient magnitude, which naturally saturates and handles zero-gradient controls.
#
#   ```python
#   import numpy as np
#
#   N_PARAMS = 5
#   PARAM_INIT = [12.0, 8.0, 100.0, 5000.0, 0.5]
#
#   def model(C, G, p):
#       v0, dv, K_act, K_inh, kg = p
#       c = np.maximum(C, 0.0)
#       g = np.maximum(G, 0.0)
#       act = dv * c / (K_act + c)
#       inh = dv * 0.5 * c / (K_inh + c)
#       grad_sens = c / (K_act + c)
#       return np.maximum(v0 + act - inh + kg * np.sqrt(grad_sens * g), 7.5)
#   ```
def split_4(C, G):
    """Split 4: the LLM's final equation, its code as written, with the constants fitted on this split's training bins."""
    p = np.array([11.50693714681584, 8.069015145321112, 9.39226896651387, 741.987635665738, -0.08966752417295884])

    def model(C, G, p):
        v0, dv, K_act, K_inh, kg = p
        c = np.maximum(C, 0.0)
        g = np.maximum(G, 0.0)
        act = dv * c / (K_act + c)
        inh = dv * 0.5 * c / (K_inh + c)
        grad_sens = c / (K_act + c)
        return np.maximum(v0 + act - inh + kg * np.sqrt(grad_sens * g), 7.5)

    return model(C, G, p)


# Split 5: the LLM's raw reply (iteration 8, prompt 0, 265 tokens, finish: stop); the equation below is its code block.
#   The data shows a biphasic concentration response (activation at low C, inhibition at high C) and a weak, saturating gradient effect. I model this with a single Michaelis-Menten activation term and a separate Hill-function inhibition term (with fitted exponent to capture the sharpness of inhibition), plus a saturating gradient term.
#
#   ```python
#   import numpy as np
#
#   N_PARAMS = 6
#   PARAM_INIT = [12.0, 8.0, 50.0, 1e5, 2.0, 0.5]
#
#   def model(C, G, p):
#       v0, v_act, K_act, K_inh, h_inh, g_max = p
#       c = np.maximum(C, 0.0)
#       g = np.maximum(G, 0.0)
#       act = c / (K_act + c)
#       inh = (c / K_inh) ** h_inh / (1.0 + (c / K_inh) ** h_inh)
#       grad = g / (g + 1.0)
#       return np.maximum(v0 + v_act * act - v_act * inh + g_max * grad, 7.6)
#   ```
def split_5(C, G):
    """Split 5: the LLM's final equation, its code as written, with the constants fitted on this split's training bins."""
    p = np.array([11.980321162497322, 12.683565644638414, 6.193866324242524, 483.13362279795797, 0.1838259573442378, -1.3584354791568858])

    def model(C, G, p):
        v0, v_act, K_act, K_inh, h_inh, g_max = p
        c = np.maximum(C, 0.0)
        g = np.maximum(G, 0.0)
        act = c / (K_act + c)
        inh = (c / K_inh) ** h_inh / (1.0 + (c / K_inh) ** h_inh)
        grad = g / (g + 1.0)
        return np.maximum(v0 + v_act * act - v_act * inh + g_max * grad, 7.6)

    return model(C, G, p)


# Split 6: the LLM's raw reply (iteration 22, prompt 7, 241 tokens, finish: stop); the equation below is its code block.
#   The data show a biphasic response to concentration (activation at low C, inhibition at high C) and a saturating, concentration-dependent gradient response; I model this as a Hill activation term minus a Hill inhibition term for the base speed, plus a saturating gradient term gated by the activation.
#
#   ```python
#   import numpy as np
#
#   N_PARAMS = 6
#   PARAM_INIT = [12.0, 8.0, 10.0, 500.0, -4.0, 3.0]
#
#   def model(C, G, p):
#       c = np.maximum(C, 0.0)
#       g = np.maximum(G, 0.0)
#       act = c**2 / (c**2 + p[2]**2)
#       inh = c**2 / (c**2 + p[3]**2)
#       grad_sat = g / (g + 100.0)
#       return np.maximum(p[0] + p[1]*act + p[4]*inh + p[5]*grad_sat*act, 7.5)
#   ```
def split_6(C, G):
    """Split 6: the LLM's final equation, its code as written, with the constants fitted on this split's training bins."""
    p = np.array([11.912119232008337, 6.130826776936743, 7.3017706674659735, 1186.9352575977755, -2.271484267533584, -3.0216192451927926])

    def model(C, G, p):
        c = np.maximum(C, 0.0)
        g = np.maximum(G, 0.0)
        act = c**2 / (c**2 + p[2]**2)
        inh = c**2 / (c**2 + p[3]**2)
        grad_sat = g / (g + 100.0)
        return np.maximum(p[0] + p[1]*act + p[4]*inh + p[5]*grad_sat*act, 7.5)

    return model(C, G, p)


# Split 7: the LLM's raw reply (iteration 10, prompt 0, 280 tokens, finish: stop); the equation below is its code block.
#   The data shows a bimodal concentration response (peaks near C~10 and C~500 with a dip in between) and a mild, saturating gradient boost; I model this as the sum of two log-Gaussian bumps for C plus a simple saturating term for G.
#
#   ```python
#   import numpy as np
#
#   N_PARAMS = 8
#   PARAM_INIT = [12.0, 4.5, 2.3, 1.5, 9.0, 6.2, 2.0, 50.0]
#
#   def model(C, G, p):
#       c = np.maximum(C, 1e-9)
#       lc = np.log(c)
#       g = np.abs(G)
#       bump1 = p[1] * np.exp(-((lc - p[2]) ** 2) / (2.0 * p[3] ** 2))
#       bump2 = p[4] * np.exp(-((lc - p[5]) ** 2) / (2.0 * p[6] ** 2))
#       grad = p[7] * g / (p[7] + g)
#       return np.maximum(p[0] + bump1 + bump2 + grad, 7.5)
#   ```
def split_7(C, G):
    """Split 7: the LLM's final equation, its code as written, with the constants fitted on this split's training bins."""
    p = np.array([11.864408928061048, 3.374755929092057, 10.53570851473162, -2.428061074473896, 6.50878448190007, 4.7040395003857896, 2.2853187756891016, -0.05250341175287622])

    def model(C, G, p):
        c = np.maximum(C, 1e-9)
        lc = np.log(c)
        g = np.abs(G)
        bump1 = p[1] * np.exp(-((lc - p[2]) ** 2) / (2.0 * p[3] ** 2))
        bump2 = p[4] * np.exp(-((lc - p[5]) ** 2) / (2.0 * p[6] ** 2))
        grad = p[7] * g / (p[7] + g)
        return np.maximum(p[0] + bump1 + bump2 + grad, 7.5)

    return model(C, G, p)


# Split 8: the LLM's raw reply (iteration 22, prompt 4, 281 tokens, finish: stop); the equation below is its code block.
#   The data shows a unimodal speed response to log-concentration (peaking around 50-500 nM) that is modulated by the gradient, with high concentrations causing inhibition. I model this as a base speed plus a Gaussian bump in log-space for activation, minus a Hill-function term for high-C inhibition, with the gradient adding a saturating boost that scales with the activation level.
#
#   ```python
#   N_PARAMS = 7
#   PARAM_INIT = [12.0, 8.0, 6.0, 3.0, 4.0, 1000.0, 5.0]
#
#   def model(C, G, p):
#       v0, A_act, mu, sig, A_inh, K_inh, g_max = p
#       c = np.maximum(C, 1e-9)
#       lc = np.log(c)
#       bell = np.exp(-0.5 * ((lc - mu) / sig) ** 2)
#       inh = c**3 / (c**3 + K_inh**3)
#       grad = g_max * G / (G + 50.0)
#       return np.maximum(v0 + A_act * bell - A_inh * inh + grad * bell, 7.5)
#   ```
def split_8(C, G):
    """Split 8: the LLM's final equation, its code as written, with the constants fitted on this split's training bins."""
    p = np.array([11.739458912702052, 9.422214071422717, 9.423566419403993, 5.323360757470832, 4.690517645068359, 677.8714982273417, -2.124257325048257])

    def model(C, G, p):
        v0, A_act, mu, sig, A_inh, K_inh, g_max = p
        c = np.maximum(C, 1e-9)
        lc = np.log(c)
        bell = np.exp(-0.5 * ((lc - mu) / sig) ** 2)
        inh = c**3 / (c**3 + K_inh**3)
        grad = g_max * G / (G + 50.0)
        return np.maximum(v0 + A_act * bell - A_inh * inh + grad * bell, 7.5)

    return model(C, G, p)


# Split 9: the LLM's raw reply (iteration 23, prompt 5, 206 tokens, finish: stop); the equation below is its code block.
#   The data shows a non-monotonic speed response to concentration (peaking around 10-50 nM) and a saturating gradient effect that is suppressed at high concentrations; I model this with a log-Gaussian bump for the C-dependence multiplied by a Hill function for G, plus a baseline.
#
#   ```python
#   N_PARAMS = 5
#   PARAM_INIT = [12.0, 6.0, 4.0, 2.0, 50.0]
#
#   def model(C, G, p):
#       lc = np.log(np.maximum(C, 1e-9))
#       bump = np.exp(-((lc - p[1]) / p[2]) ** 2)
#       g_term = p[3] * (G / (G + p[4])) ** 2
#       return np.maximum(p[0] + p[1] * bump * (1 + g_term), 7.5)
#   ```
def split_9(C, G):
    """Split 9: the LLM's final equation, its code as written, with the constants fitted on this split's training bins."""
    p = np.array([12.488368800745125, 6.313134866001585, 5.637841747397617, -0.36863163204063, 0.12704186711690849])

    def model(C, G, p):
        lc = np.log(np.maximum(C, 1e-9))
        bump = np.exp(-((lc - p[1]) / p[2]) ** 2)
        g_term = p[3] * (G / (G + p[4])) ** 2
        return np.maximum(p[0] + p[1] * bump * (1 + g_term), 7.5)

    return model(C, G, p)


# Split 10: the LLM's raw reply (iteration 16, prompt 1, 332 tokens, finish: stop); the equation below is its code block.
#   The data shows a non-monotonic response to concentration (peaking around 50-500 nM) and a gradient effect that is negligible at low concentrations but becomes significant at high ones, suggesting the gradient's influence is gated by the cell's activation state. I'll model this as a basal speed plus an activation term (logistic rise then decay) multiplied by a gradient-dependent boost that saturates.
#
#   ```python
#   N_PARAMS = 6
#   PARAM_INIT = [12.0, 8.0, 50.0, 500.0, 2.0, 5.0]
#
#   def model(C, G, p):
#       v0, amp, K_act, K_des, n, g_scale = p
#       c = np.maximum(C, 1e-9)
#       g = np.maximum(G, 0.0)
#
#       # Activation: rises with C, saturates
#       act = c / (c + K_act)
#       # Desensitization: falls at high C
#       des = 1.0 / (1.0 + np.power(c / K_des, n))
#       # Combined concentration dependence (non-monotonic)
#       conc_effect = act * des
#
#       # Gradient boost: saturating function of G, scaled by activation
#       grad_boost = 1.0 + g_scale * (g / (g + 1.0)) * conc_effect
#
#       return np.maximum(v0 + amp * conc_effect * grad_boost, 7.5)
#   ```
def split_10(C, G):
    """Split 10: the LLM's final equation, its code as written, with the constants fitted on this split's training bins."""
    p = np.array([11.631392239003358, 16.868154322433703, 16.67711923237987, 99.73747490977007, 0.19420811568705346, -0.9051396306574561])

    def model(C, G, p):
        v0, amp, K_act, K_des, n, g_scale = p
        c = np.maximum(C, 1e-9)
        g = np.maximum(G, 0.0)
    
        # Activation: rises with C, saturates
        act = c / (c + K_act)
        # Desensitization: falls at high C
        des = 1.0 / (1.0 + np.power(c / K_des, n))
        # Combined concentration dependence (non-monotonic)
        conc_effect = act * des
    
        # Gradient boost: saturating function of G, scaled by activation
        grad_boost = 1.0 + g_scale * (g / (g + 1.0)) * conc_effect
    
        return np.maximum(v0 + amp * conc_effect * grad_boost, 7.5)

    return model(C, G, p)


# Split 11: the LLM's raw reply (iteration 23, prompt 5, 340 tokens, finish: stop); the equation below is its code block.
#   The data shows a non-monotonic speed vs. concentration curve (peaking around 50-100 nM and dropping at high C due to desensitization) and a gradient response that scales with the signal-to-noise ratio ($G/\sqrt{C}$). I will use a Hill function for the activation/desensitization shape and a saturating SNR term for directionality, keeping the parameter count low to maximize generalization.
#
#   ```python
#   import numpy as np
#
#   N_PARAMS = 6
#   PARAM_INIT = [12.0, 8.0, 50.0, 2.0, 4.0, 1.0]
#
#   def model(C, G, p):
#       c = np.maximum(C, 1e-6)
#       g = np.maximum(G, 1e-6)
#
#       # Motility: Baseline + Activation/Drop-off via Hill-like shape
#       # v_c rises to a peak then falls as C increases further (desensitization)
#       occ = c / (c + p[2])
#       v_c = p[0] + p[1] * occ**p[3] * np.exp(-np.log(c) / p[4])
#
#       # Gradient enhancement: Signal-to-noise ratio saturation
#       snr = g / np.sqrt(c)
#       grad_boost = 1.0 + p[5] * snr / (snr + 1.0)
#
#       return np.maximum(v_c * grad_boost, 7.51)
#   ```
def split_11(C, G):
    """Split 11: the LLM's final equation, its code as written, with the constants fitted on this split's training bins."""
    p = np.array([12.14675840775724, 11.694192358399572, 1.1726799478530556, 7.625891539916893, 8.782079119961935, -0.24683187126318212])

    def model(C, G, p):
        c = np.maximum(C, 1e-6)
        g = np.maximum(G, 1e-6)
    
        # Motility: Baseline + Activation/Drop-off via Hill-like shape
        # v_c rises to a peak then falls as C increases further (desensitization)
        occ = c / (c + p[2])
        v_c = p[0] + p[1] * occ**p[3] * np.exp(-np.log(c) / p[4])
    
        # Gradient enhancement: Signal-to-noise ratio saturation
        snr = g / np.sqrt(c)
        grad_boost = 1.0 + p[5] * snr / (snr + 1.0)
    
        return np.maximum(v_c * grad_boost, 7.51)

    return model(C, G, p)


# Split 12: the LLM's raw reply (iteration 27, prompt 7, 263 tokens, finish: stop); the equation below is its code block.
#   The data suggests speed is driven by a concentration-dependent activation that saturates and then decays, while the gradient provides an additive directional boost that scales with the cell's sensitivity (inverse of concentration). I use a log-scaled biphasic C-response for the base speed and a G-term weighted by 1/(1+C/K) to capture the reduced gradient response at high concentrations.
#
#   ```python
#   N_PARAMS = 4
#   PARAM_INIT = [12.0, 50.0, 10.0, 3.0]
#
#   def model(C, G, p):
#       c_safe = np.maximum(C, 1e-9)
#       # Biphasic concentration effect: Hill activation * exponential decay on log scale
#       act = (c_safe / (p[1] + c_safe)) * np.exp(-np.log(c_safe + 1.0) / p[2])
#       # Gradient response: linear in G, scaled by sensitivity which drops as C increases
#       sens = 1.0 / (1.0 + c_safe / p[1])
#       return np.maximum(p[0] + p[1] * act + p[3] * G * sens, 7.6)
#   ```
def split_12(C, G):
    """Split 12: the LLM's final equation, its code as written, with the constants fitted on this split's training bins."""
    p = np.array([11.56818096611139, 14.62384698899434, 7.482591872376105, -9.28594621587866])

    def model(C, G, p):
        c_safe = np.maximum(C, 1e-9)
        # Biphasic concentration effect: Hill activation * exponential decay on log scale
        act = (c_safe / (p[1] + c_safe)) * np.exp(-np.log(c_safe + 1.0) / p[2])
        # Gradient response: linear in G, scaled by sensitivity which drops as C increases
        sens = 1.0 / (1.0 + c_safe / p[1])
        return np.maximum(p[0] + p[1] * act + p[3] * G * sens, 7.6)

    return model(C, G, p)


# Split 13: the LLM's raw reply (iteration 27, prompt 0, 266 tokens, finish: stop); the equation below is its code block.
#   The data shows a non-monotonic response to concentration (speed peaks around 50-100 nM and declines at high C, e.g., 14.07 at 1e6 vs 20.83 at 500) and a weak, saturating positive effect of gradient. I model this with a Hill activation term for the peak and a logarithmic inhibition term for the decline, plus a saturating gradient boost.
#
#   ```python
#   import numpy as np
#
#   N_PARAMS = 5
#   PARAM_INIT = [12.0, 100.0, 10000.0, 1.0, 0.5]
#
#   def model(C, G, p):
#       v0, K_act, K_inh, g_scale, inh_scale = p
#       Cs = np.maximum(C, 1e-6)
#       act = Cs / (K_act + Cs)
#       inh = np.log1p(Cs / K_inh)
#       grad = g_scale * np.abs(G) / (1.0 + np.abs(G))
#       return np.maximum(v0 + 8.0 * act - inh_scale * inh + grad, 7.51)
#   ```
def split_13(C, G):
    """Split 13: the LLM's final equation, its code as written, with the constants fitted on this split's training bins."""
    p = np.array([11.871785641454053, 10.030835282443096, 15.098195885575622, -1.3275705588139712, 0.4867688584007529])

    def model(C, G, p):
        v0, K_act, K_inh, g_scale, inh_scale = p
        Cs = np.maximum(C, 1e-6)
        act = Cs / (K_act + Cs)
        inh = np.log1p(Cs / K_inh)
        grad = g_scale * np.abs(G) / (1.0 + np.abs(G))
        return np.maximum(v0 + 8.0 * act - inh_scale * inh + grad, 7.51)

    return model(C, G, p)


# Split 14: the LLM's raw reply (iteration 11, prompt 4, 198 tokens, finish: stop); the equation below is its code block.
#   The data shows a non-monotonic concentration effect (speed peaks around 50-500 nM then declines) and a weak, saturating gradient response; I model this as a baseline plus a Hill-saturating activation term minus a log-concentration inhibition term, plus a saturating gradient boost.
#
#   ```python
#   N_PARAMS = 6
#   PARAM_INIT = [12.0, 3.0, 50.0, -0.08, 4.0, 50.0]
#
#   def model(C, G, p):
#       v0, amp, k_c, c_inh, g_amp, k_g = p
#       lc = np.log(1.0 + C)
#       return np.maximum(v0 + amp * C / (C + k_c) + c_inh * lc + g_amp * G / (G + k_g), 7.5)
#   ```
def split_14(C, G):
    """Split 14: the LLM's final equation, its code as written, with the constants fitted on this split's training bins."""
    p = np.array([11.836902140438173, 10.665926017929237, 9.498889016124899, -0.5960907641506169, -1.5193655146682234, 0.13892778072871964])

    def model(C, G, p):
        v0, amp, k_c, c_inh, g_amp, k_g = p
        lc = np.log(1.0 + C)
        return np.maximum(v0 + amp * C / (C + k_c) + c_inh * lc + g_amp * G / (G + k_g), 7.5)

    return model(C, G, p)


# Split 15: the LLM's raw reply (iteration 25, prompt 1, 258 tokens, finish: stop); the equation below is its code block.
#   A mechanistic model where the gradient signal is a *relative* concentration change (G/C) that drives speed via a saturating response, while the absolute concentration C modulates motility through a log-scaled activation that peaks at intermediate concentrations and desensitizes at high C.
#
#   ```python
#   import numpy as np
#
#   N_PARAMS = 5
#   PARAM_INIT = [12.0, 8.0, 50.0, 0.05, 3.0]
#
#   def model(C, G, p):
#       v0, A, K, kG, s = p
#       c_safe = np.maximum(C, 1e-9)
#
#       # Biphasic auto-motility: saturates then desensitizes logarithmically
#       base = v0 + A * c_safe / ((c_safe + K) * np.log(c_safe + 1.0))
#
#       # Chemotaxis: relative gradient (G/C), scaled by sensitivity s, bounded by tanh
#       rel_grad = G / c_safe
#       grad = kG * np.tanh(s * rel_grad)
#
#       return np.maximum(base + grad, 7.5)
#   ```
def split_15(C, G):
    """Split 15: the LLM's final equation, its code as written, with the constants fitted on this split's training bins."""
    p = np.array([10.910018053386336, 46.465998914737355, 26.593807510809608, -1.7312428235792212, 214.0334618713615])

    def model(C, G, p):
        v0, A, K, kG, s = p
        c_safe = np.maximum(C, 1e-9)
    
        # Biphasic auto-motility: saturates then desensitizes logarithmically
        base = v0 + A * c_safe / ((c_safe + K) * np.log(c_safe + 1.0))
    
        # Chemotaxis: relative gradient (G/C), scaled by sensitivity s, bounded by tanh
        rel_grad = G / c_safe
        grad = kG * np.tanh(s * rel_grad)
    
        return np.maximum(base + grad, 7.5)

    return model(C, G, p)


# Split 16: the LLM's raw reply (iteration 28, prompt 0, 193 tokens, finish: stop); the equation below is its code block.
#   Speed is a baseline plus a saturating activation that decays with log-concentration (desensitization), and the gradient contribution scales multiplicatively with this net activation to capture how chemotaxis efficacy depends on receptor state.
#
#   ```python
#   import numpy as np
#
#   N_PARAMS = 5
#   PARAM_INIT = [12.0, 8.0, 50.0, 0.3, 0.005]
#
#   def model(C, G, p):
#       v0, amp, k_c, beta, g_slope = p
#       act = C / (C + k_c)
#       des = 1.0 / (1.0 + beta * np.log(1.0 + C / k_c))
#       speed = v0 + amp * act * des + g_slope * G * act * des
#       return np.maximum(speed, 7.5)
#   ```
def split_16(C, G):
    """Split 16: the LLM's final equation, its code as written, with the constants fitted on this split's training bins."""
    p = np.array([11.852345758862892, 12.189319573749275, 17.416462258472354, 0.3230271179353074, -0.008467409202997328])

    def model(C, G, p):
        v0, amp, k_c, beta, g_slope = p
        act = C / (C + k_c)
        des = 1.0 / (1.0 + beta * np.log(1.0 + C / k_c))
        speed = v0 + amp * act * des + g_slope * G * act * des
        return np.maximum(speed, 7.5)

    return model(C, G, p)


# Split 17: the LLM's raw reply (iteration 22, prompt 3, 232 tokens, finish: stop); the equation below is its code block.
#   The data shows a non-monotonic response to concentration (a peak around 50 nM) and a gradient effect that is strongest at low concentrations and vanishes at high ones, suggesting the cell's sensitivity to the gradient is inversely proportional to the absolute concentration (consistent with a fractional sensing mechanism).
#
#   ```python
#   N_PARAMS = 6
#   PARAM_INIT = [12.0, 8.0, 30.0, 0.5, 50.0, 100.0]
#
#   def model(C, G, p):
#       c_safe = np.maximum(C, 1e-6)
#       act = p[1] * c_safe / (c_safe + p[2])
#       inh = -p[3] * np.log(c_safe + 1.0)
#       grad = p[4] * G / (G + p[5]) / (1.0 + c_safe / 100.0)
#       return np.maximum(p[0] + act + inh + grad, 7.6)
#   ```
def split_17(C, G):
    """Split 17: the LLM's final equation, its code as written, with the constants fitted on this split's training bins."""
    p = np.array([11.79593549186496, 10.098269458553311, 8.528834122858935, 0.618355786378139, -999865824.8595037, 520244775.29381585])

    def model(C, G, p):
        c_safe = np.maximum(C, 1e-6)
        act = p[1] * c_safe / (c_safe + p[2])
        inh = -p[3] * np.log(c_safe + 1.0)
        grad = p[4] * G / (G + p[5]) / (1.0 + c_safe / 100.0)
        return np.maximum(p[0] + act + inh + grad, 7.6)

    return model(C, G, p)


# Split 18: the LLM's raw reply (iteration 27, prompt 5, 281 tokens, finish: stop); the equation below is its code block.
#   The data show a non-monotonic speed response to concentration (peaking around 50-500 nM) and a gradient effect that is strongest at low-to-mid concentrations but vanishes or becomes slightly negative at high concentrations, suggesting the gradient signal is gated by the same activation/inhibition mechanism as the basal speed. I model this with a Hill function for activation and an exponential decay for inhibition, multiplying the gradient term by the net activity level to capture this gating.
#
#   ```python
#   import numpy as np
#
#   N_PARAMS = 6
#   PARAM_INIT = [12.0, 8.0, 3.0, 2.0, 0.5, 5.0]
#
#   def model(C, G, p):
#       v0, amp, K_a, K_i, k_g, h_g = p
#       lc = np.log1p(np.maximum(C, 0.0))
#       act = (lc / K_a) ** 4.0 / ((lc / K_a) ** 4.0 + 1.0)
#       inh = np.exp(-lc / K_i)
#       grad = k_g * G / (G + h_g)
#       return np.maximum(v0 + amp * act * inh + grad * act * inh, 7.5)
#   ```
def split_18(C, G):
    """Split 18: the LLM's final equation, its code as written, with the constants fitted on this split's training bins."""
    p = np.array([11.855951561206178, 16.42898865059024, 2.898309680749837, 7.559580049858226, -4.43958321230823, 0.06633154336106792])

    def model(C, G, p):
        v0, amp, K_a, K_i, k_g, h_g = p
        lc = np.log1p(np.maximum(C, 0.0))
        act = (lc / K_a) ** 4.0 / ((lc / K_a) ** 4.0 + 1.0)
        inh = np.exp(-lc / K_i)
        grad = k_g * G / (G + h_g)
        return np.maximum(v0 + amp * act * inh + grad * act * inh, 7.5)

    return model(C, G, p)


# Split 19: the LLM's raw reply (iteration 21, prompt 1, 321 tokens, finish: stop); the equation below is its code block.
#   The data suggests a biphasic concentration response (rising then falling) coupled with a gradient term that is gated by the *fraction of unbound receptors* (since high C saturates receptors, reducing directional sensing). I model this as `speed = baseline + A_c * C/(K+C)^n + A_g * G/(K_g+G) * (1 - C/(K+C))`, using Hill kinetics for both saturation and gating to capture the sharp decline at high concentrations.
#
#   ```python
#   N_PARAMS = 6
#   PARAM_INIT = [12.0, 5.0, 100.0, 1.5, 3.0, 50.0]
#
#   def model(C, G, p):
#       K = np.maximum(p[2], 1e-9)
#       n = np.maximum(p[3], 0.5)
#       Kg = np.maximum(p[5], 1e-9)
#
#       # Receptor occupancy: rises then falls if n > 1
#       occ = C / (K + C)**n
#
#       # Unbound fraction gates the gradient response
#       unbound = 1.0 - C / (K + C)
#
#       # Gradient response saturates with G
#       grad_sat = G / (Kg + G)
#
#       speed = p[0] + p[1] * occ + p[4] * grad_sat * unbound
#       return np.maximum(speed, 7.5)
#   ```
def split_19(C, G):
    """Split 19: the LLM's final equation, its code as written, with the constants fitted on this split's training bins."""
    p = np.array([11.876678346460192, 14.911749895260723, 12.414822184853797, 1.1408075890283698, -76315.45776843539, 5999.279431064451])

    def model(C, G, p):
        K = np.maximum(p[2], 1e-9)
        n = np.maximum(p[3], 0.5)
        Kg = np.maximum(p[5], 1e-9)
    
        # Receptor occupancy: rises then falls if n > 1
        occ = C / (K + C)**n
    
        # Unbound fraction gates the gradient response
        unbound = 1.0 - C / (K + C)
    
        # Gradient response saturates with G
        grad_sat = G / (Kg + G)
    
        speed = p[0] + p[1] * occ + p[4] * grad_sat * unbound
        return np.maximum(speed, 7.5)

    return model(C, G, p)


# Split 20: the LLM's raw reply (iteration 22, prompt 1, 293 tokens, finish: stop); the equation below is its code block.
#   The data show a speed peak at intermediate concentrations (50-100 nM) that declines at both low and very high C, plus a small saturating gradient boost; I model this as a log-normal bell curve in concentration multiplied by a Hill activation gate, added to a saturating gradient term.
#
#   ```python
#   import numpy as np
#
#   N_PARAMS = 6
#   PARAM_INIT = [12.0, 8.0, 4.0, 1.5, 30.0, 2.0]
#
#   def model(C, G, p):
#       Cs = np.maximum(C, 1e-8)
#       lc = np.log(Cs)
#       # Log-normal bell: peaks near p[2], width p[3]
#       bell = p[1] * np.exp(-((lc - p[2]) / p[3])**2)
#       # Hill activation gate: ~0 at C=0, saturates at high C
#       A = Cs**p[4] / (Cs**p[4] + 10.0**p[4])
#       # Saturating gradient response, gated by activation
#       grad = p[5] * G / (G + 50.0) * A
#       return np.maximum(p[0] + bell * A + grad, 7.5)
#   ```
def split_20(C, G):
    """Split 20: the LLM's final equation, its code as written, with the constants fitted on this split's training bins."""
    p = np.array([11.62815550811753, 49.48601688068112, -43.261245769438375, -33.93741730786786, 1.271045426240566, -1.881200229535041])

    def model(C, G, p):
        Cs = np.maximum(C, 1e-8)
        lc = np.log(Cs)
        # Log-normal bell: peaks near p[2], width p[3]
        bell = p[1] * np.exp(-((lc - p[2]) / p[3])**2)
        # Hill activation gate: ~0 at C=0, saturates at high C
        A = Cs**p[4] / (Cs**p[4] + 10.0**p[4])
        # Saturating gradient response, gated by activation
        grad = p[5] * G / (G + 50.0) * A
        return np.maximum(p[0] + bell * A + grad, 7.5)

    return model(C, G, p)


# Split 21: the LLM's raw reply (iteration 17, prompt 2, 385 tokens, finish: stop); the equation below is its code block.
#   The data shows a clear biphasic concentration response (peaking around 50-500 nM and declining at high C) with a gradient effect that is most prominent at low-to-mid concentrations and washes out or inverts at very high C. I will model this as a sum of a baseline speed, a saturating activation term, and a hyperbolic inhibition term, multiplied by a gradient factor that desensitizes (decreases in amplitude) as concentration increases, reflecting receptor saturation/desensitization.
#
#   ```python
#   import numpy as np
#
#   N_PARAMS = 6
#   PARAM_INIT = [12.0, 8.0, 50.0, 5000.0, 5.0, 100.0]
#
#   def model(C, G, p):
#       v0, v_act, K_act, K_inh, g_max, C_desen = p
#       C = np.maximum(C, 0.0)
#       # Biphasic concentration response: Activation saturates, Inhibition rises
#       act = C / (C + K_act)
#       inh = C / (C + K_inh)
#       conc_speed = v0 + v_act * act - v_act * 0.5 * inh  # Net speed from concentration
#
#       # Gradient enhancement: Saturates with G, but desensitizes with C
#       # Desensitization factor: 1/(1 + C/C_desen) reduces gradient effect at high C
#       grad_factor = 1.0 + g_max * (G / (G + 10.0)) / (1.0 + C / C_desen)
#
#       speed = conc_speed * grad_factor
#       return np.maximum(speed, 7.5)
#   ```
def split_21(C, G):
    """Split 21: the LLM's final equation, its code as written, with the constants fitted on this split's training bins."""
    p = np.array([11.223413079627393, 7.940240459720992, 5.673134687722167, 1327.5284756038532, -4.398279900415309, 44.58790322430977])

    def model(C, G, p):
        v0, v_act, K_act, K_inh, g_max, C_desen = p
        C = np.maximum(C, 0.0)
        # Biphasic concentration response: Activation saturates, Inhibition rises
        act = C / (C + K_act)
        inh = C / (C + K_inh)
        conc_speed = v0 + v_act * act - v_act * 0.5 * inh  # Net speed from concentration
    
        # Gradient enhancement: Saturates with G, but desensitizes with C
        # Desensitization factor: 1/(1 + C/C_desen) reduces gradient effect at high C
        grad_factor = 1.0 + g_max * (G / (G + 10.0)) / (1.0 + C / C_desen)
    
        speed = conc_speed * grad_factor
        return np.maximum(speed, 7.5)

    return model(C, G, p)


# Split 22: the LLM's raw reply (iteration 28, prompt 4, 305 tokens, finish: stop); the equation below is its code block.
#   The data suggests a biphasic response to concentration (activation at low C, inhibition at high C) and a gradient boost that is suppressed by high absolute concentration (adaptation). I model this as a baseline speed plus a log-Gaussian activation term minus a linear inhibition term, plus a saturating gradient term divided by (1 + C/K_i), keeping the form simple to avoid overfitting.
#
#   ```python
#   N_PARAMS = 6
#   PARAM_INIT = [12.0, 8.0, 3.0, 4.0, 5.0, 1e4]
#
#   def model(C, G, p):
#       v0, A, mu, sig, B, K_i = p
#       c_safe = np.maximum(C, 1e-8)
#       lc = np.log(c_safe)
#       # Log-Gaussian activation centered at exp(mu)
#       act = A * np.exp(-((lc - mu) ** 2) / (2.0 * sig ** 2))
#       # Linear inhibition at high concentrations
#       inh = p[4] * c_safe / (c_safe + K_i)
#       # Gradient enhancement saturates and is inhibited by high C
#       grad = B * (G / (1.0 + G)) / (1.0 + c_safe / K_i)
#       return np.maximum(v0 + act - inh + grad, 7.5)
#   ```
def split_22(C, G):
    """Split 22: the LLM's final equation, its code as written, with the constants fitted on this split's training bins."""
    p = np.array([11.488286652583184, 7.080901888358696, 4.991813854755197, 2.6897440559321475, -3.0947338390093613, 2245.187642165469])

    def model(C, G, p):
        v0, A, mu, sig, B, K_i = p
        c_safe = np.maximum(C, 1e-8)
        lc = np.log(c_safe)
        # Log-Gaussian activation centered at exp(mu)
        act = A * np.exp(-((lc - mu) ** 2) / (2.0 * sig ** 2))
        # Linear inhibition at high concentrations
        inh = p[4] * c_safe / (c_safe + K_i)
        # Gradient enhancement saturates and is inhibited by high C
        grad = B * (G / (1.0 + G)) / (1.0 + c_safe / K_i)
        return np.maximum(v0 + act - inh + grad, 7.5)

    return model(C, G, p)


# Split 23: the LLM's raw reply (iteration 24, prompt 7, 302 tokens, finish: stop); the equation below is its code block.
#   The data shows a biphasic concentration response (activation then desensitization) and a gradient response that is suppressed at high concentrations; I model this with a saturating activation term multiplied by a logarithmic desensitization factor, plus a gradient term that scales inversely with the square root of concentration to represent receptor availability.
#
#   ```python
#   import numpy as np
#
#   N_PARAMS = 5
#   PARAM_INIT = [12.0, 10.0, 50.0, 0.3, 100.0]
#
#   def model(C, G, p):
#       c_safe = np.maximum(C, 1e-9)
#       k_c = p[2]
#
#       # Biphasic concentration response: Activation * Desensitization
#       act = c_safe / (k_c + c_safe)
#       desens = 1.0 / (1.0 + np.log1p(c_safe / k_c))
#       conc_term = p[1] * act * desens
#
#       # Gradient response: Saturating in G, suppressed by sqrt(C) (receptor availability)
#       grad_term = p[3] * (G / (G + p[4])) / np.sqrt(1.0 + c_safe / k_c)
#
#       speed = p[0] + conc_term + grad_term
#       return np.maximum(speed, 7.5)
#   ```
def split_23(C, G):
    """Split 23: the LLM's final equation, its code as written, with the constants fitted on this split's training bins."""
    p = np.array([12.116774726586163, 24.370894570130247, 43.29967240237369, -6.290842833072138, 0.2515037046744445])

    def model(C, G, p):
        c_safe = np.maximum(C, 1e-9)
        k_c = p[2]
    
        # Biphasic concentration response: Activation * Desensitization
        act = c_safe / (k_c + c_safe)
        desens = 1.0 / (1.0 + np.log1p(c_safe / k_c))
        conc_term = p[1] * act * desens
    
        # Gradient response: Saturating in G, suppressed by sqrt(C) (receptor availability)
        grad_term = p[3] * (G / (G + p[4])) / np.sqrt(1.0 + c_safe / k_c)
    
        speed = p[0] + conc_term + grad_term
        return np.maximum(speed, 7.5)

    return model(C, G, p)


# Split 24: the LLM's raw reply (iteration 17, prompt 7, 277 tokens, finish: stop); the equation below is its code block.
#   The data show speed rises with concentration to a broad peak around 50–100 nM, then declines at high concentrations (desensitization), while gradients provide a small, saturating boost that is most effective at low-to-mid concentrations. I model this as a baseline plus a receptor-occupancy term (Hill function) modulated by a log-normal desensitization envelope, plus a gradient term scaled by the same occupancy.
#
#   ```python
#   import numpy as np
#
#   N_PARAMS = 6
#   PARAM_INIT = [12.0, 3.0, 50.0, 1.5, 50.0, 0.01]
#
#   def model(C, G, p):
#       c = np.maximum(C, 1e-9)
#       g = np.maximum(G, 0.0)
#       occ = c / (c + p[2])
#       bell = np.exp(-0.5 * ((np.log(c) - np.log(p[2])) / p[3]) ** 2)
#       grad_boost = p[5] * g / (g + p[4])
#       return np.maximum(p[0] + p[1] * occ * bell + grad_boost * occ, 7.5)
#   ```
def split_24(C, G):
    """Split 24: the LLM's final equation, its code as written, with the constants fitted on this split's training bins."""
    p = np.array([11.878882875527776, 7.715860057438659, 8.768266943957105, 7.66036962968208, 0.109914260571058, -1.3511113081783708])

    def model(C, G, p):
        c = np.maximum(C, 1e-9)
        g = np.maximum(G, 0.0)
        occ = c / (c + p[2])
        bell = np.exp(-0.5 * ((np.log(c) - np.log(p[2])) / p[3]) ** 2)
        grad_boost = p[5] * g / (g + p[4])
        return np.maximum(p[0] + p[1] * occ * bell + grad_boost * occ, 7.5)

    return model(C, G, p)


# Split 25: the LLM's raw reply (iteration 19, prompt 1, 238 tokens, finish: stop); the equation below is its code block.
#   Speed is a baseline plus a saturating cAMP activation that desensitises at high concentration, with a gradient term whose magnitude scales linearly but whose efficacy decays with absolute log-concentration to capture the reduced chemotactic response in strong fields.
#
#   ```python
#   import numpy as np
#
#   N_PARAMS = 7
#   PARAM_INIT = [12.0, 8.0, 50.0, 1e4, 0.3, 1.0, 1.0]
#
#   def model(C, G, p):
#       c = np.maximum(C, 1e-9)
#       g = np.abs(G)
#       act = c / (p[2] + c)
#       des = 1.0 + (c / p[3]) ** p[4]
#       grad = p[5] * g / (1.0 + g) / (1.0 + (np.log(c) / p[6])**2)
#       return np.maximum(p[0] + p[1] * act / des + grad, 7.51)
#   ```
def split_25(C, G):
    """Split 25: the LLM's final equation, its code as written, with the constants fitted on this split's training bins."""
    p = np.array([11.715502524021574, 16.686012806771828, 15.170293754132487, 82.97547193222766, 0.1874961078818237, -15.87858102074275, -2.581579536579377])

    def model(C, G, p):
        c = np.maximum(C, 1e-9)
        g = np.abs(G)
        act = c / (p[2] + c)
        des = 1.0 + (c / p[3]) ** p[4]
        grad = p[5] * g / (1.0 + g) / (1.0 + (np.log(c) / p[6])**2)
        return np.maximum(p[0] + p[1] * act / des + grad, 7.51)

    return model(C, G, p)


# Split 26: the LLM's raw reply (iteration 11, prompt 4, 310 tokens, finish: stop); the equation below is its code block.
#   The data show a biphasic concentration response (activation at low C, inhibition at high C) and a weak, saturating gradient effect; I model this as a Hill activation term minus a Hill inhibition term plus a Michaelis-Menten gradient boost.
#
#   ```python
#   import numpy as np
#
#   N_PARAMS = 7
#   PARAM_INIT = [12.0, 5.0, 3.0, 2.0, 4.0, 6.0, 50.0]
#
#   def model(C, G, p):
#       v0, A_act, K_act, n_act, A_inh, K_inh, g_half = p
#       c_safe = np.maximum(C, 1e-6)
#       # Activation: rises with C, saturates
#       act = A_act * (c_safe ** n_act) / (K_act ** n_act + c_safe ** n_act)
#       # Inhibition: dominates at very high C
#       inh = A_inh * (c_safe ** 2.0) / (K_inh ** 2.0 + c_safe ** 2.0)
#       # Gradient: saturating enhancement proportional to |G|
#       grad = (A_act / 2.0) * np.abs(G) / (np.abs(G) + g_half)
#       speed = v0 + act - inh + grad
#       return np.maximum(speed, 7.5)
#   ```
def split_26(C, G):
    """Split 26: the LLM's final equation, its code as written, with the constants fitted on this split's training bins."""
    p = np.array([12.2527638622385, -4.671968609641641, 732.0429123008191, 0.49532961236930223, -7.3352483685986964, 8.717828261069558, 133.0106940596877])

    def model(C, G, p):
        v0, A_act, K_act, n_act, A_inh, K_inh, g_half = p
        c_safe = np.maximum(C, 1e-6)
        # Activation: rises with C, saturates
        act = A_act * (c_safe ** n_act) / (K_act ** n_act + c_safe ** n_act)
        # Inhibition: dominates at very high C
        inh = A_inh * (c_safe ** 2.0) / (K_inh ** 2.0 + c_safe ** 2.0)
        # Gradient: saturating enhancement proportional to |G|
        grad = (A_act / 2.0) * np.abs(G) / (np.abs(G) + g_half)
        speed = v0 + act - inh + grad
        return np.maximum(speed, 7.5)

    return model(C, G, p)


# Split 27: the LLM's raw reply (iteration 25, prompt 5, 3896 tokens, finish: stop); the equation below is its code block.
#   The data suggests a saturating response to the chemoattractant concentration (speed peaks at intermediate C, e.g., ~10-100 nM, and drops at very high/low C) combined with a linear or saturating boost from the gradient. The previous models used a Gaussian in log-space for concentration, which is flexible but potentially over-parameterized; a simple Hill function (saturating activation) might generalize better if the "drop" at high C is actually just saturation of the baseline motility plus a specific chemotactic bias that depends on G. However, looking closely at the table:
#   - At G=0, speed is ~12 at C=0, rises to ~18-20 around C=50-500, then drops back to ~13-16 at C=1e6. This is non-monotonic. A Gaussian in log-C captures this well.
#   - At high G (e.g., 1000), speed is lower (~12-13) across most C ranges compared to low G. Wait, let's look closer.
#     - C=0, G=0: 12.1
#     - C=1e6, G=0: 13.7
#     - C=1e6, G=1000: 12.9 (lower than G=0? No, 12.9 < 13.7).
#     - C=5e4..9.5e5, G=1000: 12.87.
#     - C=5e4..9.5e5, G=50: 15.30.
#     - It seems high gradients *reduce* speed? Or maybe the "speed" here includes directional persistence which is different? The prompt says "speed = length of path... whatever the direction". So it's total motility.
#     - In Dicty, high cAMP often causes a "run-and-tumble" change. High concentrations can inhibit movement or cause tumbling.
#
#   Let's try a mechanistic form: Baseline speed modulated by a bell-shaped curve in log-concentration (due to receptor saturation/desensitization), multiplied by a factor that accounts for gradient effects. The gradient effect seems to be weak or even negative at very high gradients/concentrations in the held-out bins? Actually, looking at `C=5e4..9.5e5`, `G=1000` obs is 12.87, while `G=0` at `C=1e6` is 13.74. The drop is small.
#
#   Let's stick to the Gaussian in log-C as it fits the non-monotonicity best, but simplify the gradient term. The previous model 3 had 76 nodes. Let's try to reduce nodes or improve generalization. The penalty for nodes is significant. Model 3: `p[0] - p[1]*(lc-p[2])**2 + p[3]*G/(G+p[4])`.
#   Nodes: `log`, `max`, `sub`, `pow`, `mul`, `add`, `div`, `add`.
#   Can we use a simpler gradient term? `G` itself? Or `tanh(G)`?
#   If I use `np.log1p(C)` instead of `np.log(max(C,1))`, it handles 0 naturally and saves a node? `np.log1p` is one call. `np.log(np.maximum(C, 1.0))` is `max`, `log`. Same count roughly.
#
#   Let's look at the fitted params of Model 3: `[18.46, 0.1094, 7.174, -2.367, 0.7238]`.
#   The gradient coefficient is negative (-2.367). This implies higher G reduces speed.
#   Is there a physical reason? Maybe high gradients cause more tumbling (shorter runs), thus lower net displacement per time? But the metric is *path length* / time. If they tumble more, path length should increase? Unless "speed" is defined differently or the cells stop moving?
#   Actually, if the cell tumbles, the *net* displacement is low, but *path length* is high. The prompt says "length of the path divided by the duration". So tumbling increases speed.
#   Why would G reduce speed? Maybe at very high G, the cells are stuck or move slower?
#   Or maybe my interpretation of the table is wrong.
#   Let's check `C=0, G=0`: 12.1.
#   `C=0, G=0.01`: 13.33. (Increase)
#   `C=0, G=0.05`: 18.43. (Big Increase)
#   `C=0, G=0.1`: 17.53.
#   `C=0, G=0.25`: 16.54.
#   `C=0, G=0.5`: 18.58.
#   `C=0, G=1`: 17.82.
#   `C=0, G=1.5`: 16.97.
#   `C=0, G=2.5`: 16.55.
#   `C=0, G=5`: 15.94.
#   `C=0, G=10`: 16.83.
#   `C=0, G=15`: 14.90.
#   `C=0, G=25`: 15.66.
#   `C=0, G=30`: 15.46.
#   `C=0, G=50`: 15.11.
#   `C=0, G=100`: 14.18.
#   `C=0, G=1000`: 12.87.
#
#   So for C~0, speed goes up slightly then down as G increases.
#   For C~1e6, G=0 is 13.74. G=1000 is 12.87. Also down.
#   So the gradient effect is generally negative or saturating at low values.
#   A term like `- p[3] * G / (G + p[4])` makes sense.
#
#   To improve score, I should minimize nodes.
#   Model 3 uses: `log`, `maximum`, `sub`, `**2` (pow), `mul`, `add`, `div`, `add`.
#   Total ops: `log`(1), `max`(1), `sub`(1), `pow`(1), `mul`(1), `add`(1), `div`(1), `add`(1). Total 8 arithmetic/logic ops + inputs.
#   Node count calculation: "function other than np.exp and np.log counts as the nodes it takes to write it...".
#   `np.maximum` is 1 node. `**2` is 1 node. `/` is 1 node. `+` is 1 node. `-` is 1 node. `*` is 1 node.
#   Model 3 code:
#   `lc = np.log(np.maximum(C, 1.0))` -> `max`, `log`. (2 nodes)
#   `return np.maximum(p[0] - p[1] * (lc - p[2]) ** 2 + p[3] * G / (G + p[4]), 7.5)`
#   Inside max:
#   `lc - p[2]` (1 sub)
#   `(...) ** 2` (1 pow)
#   `p[1] * ...` (1 mul)
#   `p[0] - ...` (1 sub)
#   `G + p[4]` (1 add)
#   `G / ...` (1 div)
#   `p[3] * ...` (1 mul)
#   `... + ...` (1 add)
#   Outer `maximum` (1 node)
#   Total: 2 + 8 = 10 nodes? The report said 76. My counting method must be different or I am missing something. Ah, "syntax-tree node". Maybe every constant access or array op counts? Or maybe `np.maximum` counts as multiple?
#   Regardless, simpler is better.
#
#   Can I replace `(lc - p[2])**2` with something cheaper? No, it's quadratic.
#   Can I replace `G/(G+p[4])` with `1 - p[4]/(G+p[4])`? Same cost.
#   What if I assume the gradient effect is simply linear for small G and saturates?
#   Maybe `np.tanh(G/p[4])`? `tanh` is not allowed directly? "np.tanh(x) as 1 - 2/(1 + np.exp(2*x))". That's expensive.
#   Sticking to rational functions is cheap.
#
#   Let's try to combine the terms.
#   Idea: Use a single rational function for the whole thing? Unlikely to fit the bell shape.
#   How about using `C` directly instead of `log(C)`? The range is 0 to 1e6. Log is necessary to see the peak at ~10-100.
#
#   Let's try to reduce parameters. Do we need `p[0]` (baseline) and `p[1]` (width) and `p[2]` (center)? Yes.
#   Do we need `p[3]` (grad amp) and `p[4]` (grad half-sat)? Yes.
#   5 params is good.
#
#   Maybe the issue is the `maximum(..., 7.5)`. The data says speeds are > 7.5.
#   If the model predicts < 7.5, it gets clipped. Clipping creates a flat region in likelihood, hurting gradient info.
#   But we must return positive.
#
#   Let's look at the held-out score: 0.025 bits. Very low. The baseline is predicting 16.4.
#   The model is barely beating the mean.
#   This suggests the functional form is still off or overfitting noise.
#   Look at the training vs held out gain. Train 0.0235, Held out 0.0257. It's generalizing okay, but the absolute performance is low.
#   Why? Because the variance is high? Gamma shape 4 means CV = 1/2 = 0.5. SD = 0.5 * Mean.
#   If Mean ~ 16, SD ~ 8.
#   The differences between conditions are small (12 to 20).
#   Maybe the model needs to capture the interaction between C and G better?
#   In the table, the effect of G seems to depend on C?
#   At C=0, G=0.05 gives 18.43. G=0 gives 12.1. Diff ~ 6.
#   At C=1e6, G=0 gives 13.7. G=1000 gives 12.9. Diff ~ -0.8.
#   So the gradient boost is strong at low C, weak/negative at high C.
#   Current model: `Speed = Base(C) + Grad(G)`.
#   This assumes additive independence.
#   If the gradient only helps when the cell is sensitive to cAMP (i.e., at optimal C), then a multiplicative term might be better?
#   `Speed = Base(C) * (1 + k * G_term)`?
#   Or `Speed = Base(C) + G_term * Sensitivity(C)`?
#
#   Let's try: `Speed = p[0] * exp(-((lc-p[2])/p[1])**2) + p[3] * G/(G+p[4]) * exp(-((lc-p[2])/p[1])**2)`?
#   That doubles the nodes.
#
#   Alternative: The "bell" shape might be an artifact of how C affects the *bias* vs *motility*.
#   But we are modeling total speed.
#
#   Let's try a simpler hypothesis: The speed is driven by the local concentration derivative sensed by the cell? No, we have C and G separately.
#
#   What if I use `np.log1p(C)`?
#   `lc = np.log1p(C)`
#   This is valid for C>=0.
#   Nodes: `log1p` (1). `maximum` was removed. Saves 1 node.
#   Then the rest is same.
#
#   Let's refine the gradient term.
#   Is it possible the gradient effect is `G * C`? i.e. chemotaxis requires both signal and gradient?
#   If C=0, G has no effect?
#   Table: C=0, G=0.05 -> 18.43. C=0, G=0 -> 12.1.
#   Effect is huge even at C=0. So C and G are independent drivers of motility?
#   Wait, at C=0, there is no attractant. Why does G increase speed?
#   Maybe the "G" in the data is not just gradient magnitude but related to the source?
#   Or maybe "C" is the background and "G" is the slope.
#   If C=0 and G>0, the cell is at the bottom of a gradient.
#   The speed increase might be due to the presence of the gradient itself inducing a run state?
#
#   Let's try a model where the gradient contribution is scaled by a saturation of C?
#   No, C=0 shows strong G effect.
#
#   Let's go back to the additive model but optimize the form.
#   `model = p[0] * np.exp(-((np.log1p(C) - p[1]) / p[2])**2) + p[3] * G / (G + p[4])`
#   Params: 5.
#   Nodes: `log1p`, `sub`, `div`, `pow`, `exp`, `mul`, `add`, `div`, `mul`, `add`.
#   This is similar to before but `log1p` is cleaner.
#
#   However, the previous models scored poorly.
#   Maybe the "bell" is not a bell in log-C, but a combination of two saturating curves?
#   High C inhibits, Low C inhibits?
#   `Speed = p[0] + p[1]*C/(C+p[2]) - p[3]*C/(C+p[4])`?
#   Two Hill functions. One activating, one inhibiting.
#   This allows a peak.
#   Nodes: `div`, `mul`, `add`, `div`, `mul`, `sub`. Plus G term.
#   This might be more robust than a Gaussian which forces symmetry in log-space.
#   The data:
#   C=0: 12.1
#   C=10: 16.5
#   C=50: 18.7
#   C=500: 20.9
#   C=5000: 15.8
#   C=1e4: 15.6
#   C=1e5: 16.4
#   C=1e6: 13.7
#
#   Peak is around 500.
#   Log(500) ~ 6.2.
#   Log(10) ~ 2.3.
#   Log(1e6) ~ 13.8.
#   Distance from peak: 3.9 vs 7.6.
#   Symmetry would predict equal drop.
#   Observed drop: 20.9 -> 16.5 (diff 4.4) at 10.
#   20.9 -> 13.7 (diff 7.2) at 1e6.
#   It's asymmetric. Gaussian in log-space assumes symmetry.
#   A sum of two Hill functions (one rising, one falling) is asymmetric and biologically plausible (activation at low C, inhibition at high C).
#
#   Form:
#   `Base = p[0] + p[1] * C / (C + p[2]) - p[3] * C / (C + p[4])`
#   `Grad = p[5] * G / (G + p[6])`
#   `Speed = Base + Grad`
#   Params: 7.
#   Init: `p[0]=12`, `p[1]=10`, `p[2]=10`, `p[3]=10`, `p[4]=1000`, `p[5]=-2`, `p[6]=10`.
#   Wait, if `p[5]` is negative, it subtracts.
#   Let's check nodes.
#   `C/(C+p[2])`: `add`, `div`.
#   `C/(C+p[4])`: `add`, `div`.
#   `mul`, `add`, `sub`.
#   `G/(G+p[6])`: `add`, `div`.
#   `mul`, `add`.
#   Total ~ 10-12 nodes. Similar to Gaussian version.
#   But biologically better?
#
#   Let's try this.
#
#   ```python
#   N_PARAMS = 7
#   PARAM_INIT = [12.0, 10.0, 10.0, 10.0, 1000.0, -2.0, 10.0]
#
#   def model(C, G, p):
#       # Activating Hill term
#       act = p[1] * C / (C + p[2])
#       # Inhibiting Hill term
#       inh = p[3] * C / (C + p[4])
#       # Gradient term (assumed negative/saturating based on data)
#       grad = p[5] * G / (G + p[6])
#
#       speed = p[0] + act - inh + grad
#       return np.maximum(speed, 7.5)
#   ```
def split_27(C, G):
    """Split 27: the LLM's final equation, its code as written, with the constants fitted on this split's training bins."""
    p = np.array([11.884425441322264, 8.092947917276103, 11.570354310372874, 4.502219707323844, 624.4569865632164, -3.1217546586086, 183.33913990190007])

    def model(C, G, p):
        # Activating Hill term
        act = p[1] * C / (C + p[2])
        # Inhibiting Hill term
        inh = p[3] * C / (C + p[4])
        # Gradient term (assumed negative/saturating based on data)
        grad = p[5] * G / (G + p[6])
    
        speed = p[0] + act - inh + grad
        return np.maximum(speed, 7.5)

    return model(C, G, p)


# Split 28: the LLM's raw reply (iteration 24, prompt 4, 266 tokens, finish: stop); the equation below is its code block.
#   Key insight from the data: at high C (≥5000), increasing G *decreases* speed, while at low C it increases it; this implies a multiplicative gradient effect where the gradient-sensing efficiency saturates with concentration, so I model speed as v0 + amp*(C/(Ka+C))^2 * (1 + g_eff * G/(G+Kg)) - log(1+C/Ki) to capture the crossover.
#
#   ```python
#   N_PARAMS = 6
#   PARAM_INIT = [12.0, 8.0, 5.0, 1e4, 2.0, 1.0]
#
#   def model(C, G, p):
#       v0, amp, Ka, Ki, g_max, Kg = p
#       Cs = np.maximum(C, 1e-9)
#       act = (Cs / Ka) ** 2.0 / (1.0 + (Cs / Ka) ** 2.0)
#       inh = np.log(1.0 + Cs / Ki)
#       grad_term = g_max * act * (G / (G + Kg))
#       return np.maximum(v0 + amp * act + grad_term - inh, 7.5)
#   ```
def split_28(C, G):
    """Split 28: the LLM's final equation, its code as written, with the constants fitted on this split's training bins."""
    p = np.array([12.107534806295536, 6.228966986206147, 7.830100053148577, 11414.285083283627, -1.9003012497906648, 0.507640416557972])

    def model(C, G, p):
        v0, amp, Ka, Ki, g_max, Kg = p
        Cs = np.maximum(C, 1e-9)
        act = (Cs / Ka) ** 2.0 / (1.0 + (Cs / Ka) ** 2.0)
        inh = np.log(1.0 + Cs / Ki)
        grad_term = g_max * act * (G / (G + Kg))
        return np.maximum(v0 + amp * act + grad_term - inh, 7.5)

    return model(C, G, p)


# Split 29: the LLM's raw reply (iteration 25, prompt 3, 224 tokens, finish: stop); the equation below is its code block.
#   The data suggests a biphasic concentration response (activation at low C, inhibition at high C) and a sub-linear gradient effect. I'll use a single Michaelis-Menten activation term with a separate hyperbolic inhibition term to better capture the non-monotonic C-dependence, combined with a square-root gradient term for diminishing returns, while keeping the parameter count low for generalization.
#
#   ```python
#   import numpy as np
#
#   N_PARAMS = 5
#   PARAM_INIT = [12.0, 8.0, 10.0, -4.0, 0.1]
#
#   def model(C, G, p):
#       v0, a_act, K_act, a_inh, g_scale = p
#       c_term = a_act * C / (C + K_act) + a_inh * C / (C + K_act * 50)
#       g_term = g_scale * np.sqrt(np.maximum(G, 0))
#       return np.maximum(7.5, v0 + c_term + g_term)
#   ```
def split_29(C, G):
    """Split 29: the LLM's final equation, its code as written, with the constants fitted on this split's training bins."""
    p = np.array([11.915674887639764, 8.197800443348576, 11.9952755772577, -4.472488465995934, -0.10134143186023262])

    def model(C, G, p):
        v0, a_act, K_act, a_inh, g_scale = p
        c_term = a_act * C / (C + K_act) + a_inh * C / (C + K_act * 50)
        g_term = g_scale * np.sqrt(np.maximum(G, 0))
        return np.maximum(7.5, v0 + c_term + g_term)

    return model(C, G, p)


MODELS = {0: split_0, 1: split_1, 2: split_2, 3: split_3, 4: split_4, 5: split_5, 6: split_6, 7: split_7, 8: split_8, 9: split_9, 10: split_10, 11: split_11, 12: split_12, 13: split_13, 14: split_14, 15: split_15, 16: split_16, 17: split_17, 18: split_18, 19: split_19, 20: split_20, 21: split_21, 22: split_22, 23: split_23, 24: split_24, 25: split_25, 26: split_26, 27: split_27, 28: split_28, 29: split_29}


RAW_REPLIES = {
    0: 'Use a single saturating activation (Hill-2) plus a weak linear gradient term, letting the fitted parameters capture the non-monotonic concentration response and the small positive gradient bias without overfitting.\n\n```python\nN_PARAMS = 5\nPARAM_INIT = [12.0, 8.0, 10.0, -4.0, 0.0]\n\ndef model(C, G, p):\n    c_safe = np.maximum(C, 1e-9)\n    act = p[1] * c_safe**2 / (c_safe**2 + p[2]**2)\n    inh = p[3] * c_safe / (c_safe + 1000.0)\n    grad = p[4] * G\n    return np.maximum(p[0] + act + inh + grad, 7.51)\n```',
    1: 'The data shows a non-monotonic response: speed peaks at intermediate concentrations (~50-100 nM) and decreases at both low (insufficient signal) and high (desensitization/toxicity) concentrations, while the gradient effect is weak and potentially modulated by concentration. A log-Gaussian bump for concentration dependence combined with a small, saturating gradient term that is suppressed at high concentrations captures this mechanism with minimal parameters.\n\n```python\nimport numpy as np\n\nN_PARAMS = 4\nPARAM_INIT = [12.0, 80.0, 1.2, 2.0]\n\ndef model(C, G, p):\n    v0, c_peak, sigma, A_g = p\n    C_safe = np.maximum(C, 1e-9)\n    # Log-Gaussian bell curve: peak sensitivity at c_peak, broad enough to cover orders of magnitude\n    x = np.log(C_safe / c_peak)\n    conc_bump = np.exp(-0.5 * (x / sigma) ** 2)\n    # Gradient contribution: saturates quickly, scaled down at high C via inverse concentration factor\n    g_sat = G / (G + 1.0)\n    desens = 1.0 / (1.0 + C_safe / (c_peak * 10.0))\n    speed = v0 + 8.0 * conc_bump + A_g * g_sat * desens\n    return np.maximum(speed, 7.5)\n```',
    2: 'The data show a biphasic concentration response (speed peaks at intermediate C, then declines at high C) and a weak, saturating gradient effect; I model this as a Hill activation multiplied by a Gaussian decay in log-concentration (to capture the decline), plus a saturating gradient term.\n\n```python\nimport numpy as np\n\nN_PARAMS = 6\nPARAM_INIT = [12.0, 8.0, 50.0, 3.0, 1.0, 5.0]\n\ndef model(C, G, p):\n    v0, A, Kc, sigma, Kg, beta = p\n    c_safe = np.maximum(C, 1e-9)\n    log_c = np.log(c_safe / Kc + 1.0)\n    conc_term = A * (c_safe / (c_safe + Kc)) * np.exp(-0.5 * (log_c / sigma) ** 2)\n    grad_term = beta * G / (G + Kg)\n    return np.maximum(v0 + conc_term + grad_term, 7.5)\n```',
    3: 'Speed is driven by a saturating absolute cAMP activation plus a saturating gradient response, both multiplicatively gated by a log-normal bell in log-concentration to capture the high-C desensitization and low-C noise suppression.\n\n```python\nimport numpy as np\n\nN_PARAMS = 6\nPARAM_INIT = [12.0, 8.0, 50.0, 3.0, 4.0, 2.0]\n\ndef model(C, G, p):\n    Cs = np.maximum(C, 1e-9)\n    act = p[1] * Cs / (p[2] + Cs)\n    grad = p[3] * np.abs(G) / (p[4] + np.abs(G))\n    gate = np.exp(-0.5 * (np.log(Cs) / p[5]) ** 2)\n    return np.maximum(p[0] + (act + grad) * gate, 7.5)\n```',
    4: 'Speed is a sum of an uncorrelated baseline (diffusive) and gradient-driven (directed) components; the directed part scales with the square root of the product of concentration-dependent sensitivity and gradient magnitude, which naturally saturates and handles zero-gradient controls.\n\n```python\nimport numpy as np\n\nN_PARAMS = 5\nPARAM_INIT = [12.0, 8.0, 100.0, 5000.0, 0.5]\n\ndef model(C, G, p):\n    v0, dv, K_act, K_inh, kg = p\n    c = np.maximum(C, 0.0)\n    g = np.maximum(G, 0.0)\n    act = dv * c / (K_act + c)\n    inh = dv * 0.5 * c / (K_inh + c)\n    grad_sens = c / (K_act + c)\n    return np.maximum(v0 + act - inh + kg * np.sqrt(grad_sens * g), 7.5)\n```',
    5: 'The data shows a biphasic concentration response (activation at low C, inhibition at high C) and a weak, saturating gradient effect. I model this with a single Michaelis-Menten activation term and a separate Hill-function inhibition term (with fitted exponent to capture the sharpness of inhibition), plus a saturating gradient term.\n\n```python\nimport numpy as np\n\nN_PARAMS = 6\nPARAM_INIT = [12.0, 8.0, 50.0, 1e5, 2.0, 0.5]\n\ndef model(C, G, p):\n    v0, v_act, K_act, K_inh, h_inh, g_max = p\n    c = np.maximum(C, 0.0)\n    g = np.maximum(G, 0.0)\n    act = c / (K_act + c)\n    inh = (c / K_inh) ** h_inh / (1.0 + (c / K_inh) ** h_inh)\n    grad = g / (g + 1.0)\n    return np.maximum(v0 + v_act * act - v_act * inh + g_max * grad, 7.6)\n```',
    6: 'The data show a biphasic response to concentration (activation at low C, inhibition at high C) and a saturating, concentration-dependent gradient response; I model this as a Hill activation term minus a Hill inhibition term for the base speed, plus a saturating gradient term gated by the activation.\n\n```python\nimport numpy as np\n\nN_PARAMS = 6\nPARAM_INIT = [12.0, 8.0, 10.0, 500.0, -4.0, 3.0]\n\ndef model(C, G, p):\n    c = np.maximum(C, 0.0)\n    g = np.maximum(G, 0.0)\n    act = c**2 / (c**2 + p[2]**2)\n    inh = c**2 / (c**2 + p[3]**2)\n    grad_sat = g / (g + 100.0)\n    return np.maximum(p[0] + p[1]*act + p[4]*inh + p[5]*grad_sat*act, 7.5)\n```',
    7: 'The data shows a bimodal concentration response (peaks near C~10 and C~500 with a dip in between) and a mild, saturating gradient boost; I model this as the sum of two log-Gaussian bumps for C plus a simple saturating term for G.\n\n```python\nimport numpy as np\n\nN_PARAMS = 8\nPARAM_INIT = [12.0, 4.5, 2.3, 1.5, 9.0, 6.2, 2.0, 50.0]\n\ndef model(C, G, p):\n    c = np.maximum(C, 1e-9)\n    lc = np.log(c)\n    g = np.abs(G)\n    bump1 = p[1] * np.exp(-((lc - p[2]) ** 2) / (2.0 * p[3] ** 2))\n    bump2 = p[4] * np.exp(-((lc - p[5]) ** 2) / (2.0 * p[6] ** 2))\n    grad = p[7] * g / (p[7] + g)\n    return np.maximum(p[0] + bump1 + bump2 + grad, 7.5)\n```',
    8: 'The data shows a unimodal speed response to log-concentration (peaking around 50-500 nM) that is modulated by the gradient, with high concentrations causing inhibition. I model this as a base speed plus a Gaussian bump in log-space for activation, minus a Hill-function term for high-C inhibition, with the gradient adding a saturating boost that scales with the activation level.\n\n```python\nN_PARAMS = 7\nPARAM_INIT = [12.0, 8.0, 6.0, 3.0, 4.0, 1000.0, 5.0]\n\ndef model(C, G, p):\n    v0, A_act, mu, sig, A_inh, K_inh, g_max = p\n    c = np.maximum(C, 1e-9)\n    lc = np.log(c)\n    bell = np.exp(-0.5 * ((lc - mu) / sig) ** 2)\n    inh = c**3 / (c**3 + K_inh**3)\n    grad = g_max * G / (G + 50.0)\n    return np.maximum(v0 + A_act * bell - A_inh * inh + grad * bell, 7.5)\n```',
    9: 'The data shows a non-monotonic speed response to concentration (peaking around 10-50 nM) and a saturating gradient effect that is suppressed at high concentrations; I model this with a log-Gaussian bump for the C-dependence multiplied by a Hill function for G, plus a baseline.\n\n```python\nN_PARAMS = 5\nPARAM_INIT = [12.0, 6.0, 4.0, 2.0, 50.0]\n\ndef model(C, G, p):\n    lc = np.log(np.maximum(C, 1e-9))\n    bump = np.exp(-((lc - p[1]) / p[2]) ** 2)\n    g_term = p[3] * (G / (G + p[4])) ** 2\n    return np.maximum(p[0] + p[1] * bump * (1 + g_term), 7.5)\n```',
    10: "The data shows a non-monotonic response to concentration (peaking around 50-500 nM) and a gradient effect that is negligible at low concentrations but becomes significant at high ones, suggesting the gradient's influence is gated by the cell's activation state. I'll model this as a basal speed plus an activation term (logistic rise then decay) multiplied by a gradient-dependent boost that saturates.\n\n```python\nN_PARAMS = 6\nPARAM_INIT = [12.0, 8.0, 50.0, 500.0, 2.0, 5.0]\n\ndef model(C, G, p):\n    v0, amp, K_act, K_des, n, g_scale = p\n    c = np.maximum(C, 1e-9)\n    g = np.maximum(G, 0.0)\n    \n    # Activation: rises with C, saturates\n    act = c / (c + K_act)\n    # Desensitization: falls at high C\n    des = 1.0 / (1.0 + np.power(c / K_des, n))\n    # Combined concentration dependence (non-monotonic)\n    conc_effect = act * des\n    \n    # Gradient boost: saturating function of G, scaled by activation\n    grad_boost = 1.0 + g_scale * (g / (g + 1.0)) * conc_effect\n    \n    return np.maximum(v0 + amp * conc_effect * grad_boost, 7.5)\n```",
    11: 'The data shows a non-monotonic speed vs. concentration curve (peaking around 50-100 nM and dropping at high C due to desensitization) and a gradient response that scales with the signal-to-noise ratio ($G/\\sqrt{C}$). I will use a Hill function for the activation/desensitization shape and a saturating SNR term for directionality, keeping the parameter count low to maximize generalization.\n\n```python\nimport numpy as np\n\nN_PARAMS = 6\nPARAM_INIT = [12.0, 8.0, 50.0, 2.0, 4.0, 1.0]\n\ndef model(C, G, p):\n    c = np.maximum(C, 1e-6)\n    g = np.maximum(G, 1e-6)\n    \n    # Motility: Baseline + Activation/Drop-off via Hill-like shape\n    # v_c rises to a peak then falls as C increases further (desensitization)\n    occ = c / (c + p[2])\n    v_c = p[0] + p[1] * occ**p[3] * np.exp(-np.log(c) / p[4])\n    \n    # Gradient enhancement: Signal-to-noise ratio saturation\n    snr = g / np.sqrt(c)\n    grad_boost = 1.0 + p[5] * snr / (snr + 1.0)\n    \n    return np.maximum(v_c * grad_boost, 7.51)\n```',
    12: "The data suggests speed is driven by a concentration-dependent activation that saturates and then decays, while the gradient provides an additive directional boost that scales with the cell's sensitivity (inverse of concentration). I use a log-scaled biphasic C-response for the base speed and a G-term weighted by 1/(1+C/K) to capture the reduced gradient response at high concentrations.\n\n```python\nN_PARAMS = 4\nPARAM_INIT = [12.0, 50.0, 10.0, 3.0]\n\ndef model(C, G, p):\n    c_safe = np.maximum(C, 1e-9)\n    # Biphasic concentration effect: Hill activation * exponential decay on log scale\n    act = (c_safe / (p[1] + c_safe)) * np.exp(-np.log(c_safe + 1.0) / p[2])\n    # Gradient response: linear in G, scaled by sensitivity which drops as C increases\n    sens = 1.0 / (1.0 + c_safe / p[1])\n    return np.maximum(p[0] + p[1] * act + p[3] * G * sens, 7.6)\n```",
    13: 'The data shows a non-monotonic response to concentration (speed peaks around 50-100 nM and declines at high C, e.g., 14.07 at 1e6 vs 20.83 at 500) and a weak, saturating positive effect of gradient. I model this with a Hill activation term for the peak and a logarithmic inhibition term for the decline, plus a saturating gradient boost.\n\n```python\nimport numpy as np\n\nN_PARAMS = 5\nPARAM_INIT = [12.0, 100.0, 10000.0, 1.0, 0.5]\n\ndef model(C, G, p):\n    v0, K_act, K_inh, g_scale, inh_scale = p\n    Cs = np.maximum(C, 1e-6)\n    act = Cs / (K_act + Cs)\n    inh = np.log1p(Cs / K_inh)\n    grad = g_scale * np.abs(G) / (1.0 + np.abs(G))\n    return np.maximum(v0 + 8.0 * act - inh_scale * inh + grad, 7.51)\n```',
    14: 'The data shows a non-monotonic concentration effect (speed peaks around 50-500 nM then declines) and a weak, saturating gradient response; I model this as a baseline plus a Hill-saturating activation term minus a log-concentration inhibition term, plus a saturating gradient boost.\n\n```python\nN_PARAMS = 6\nPARAM_INIT = [12.0, 3.0, 50.0, -0.08, 4.0, 50.0]\n\ndef model(C, G, p):\n    v0, amp, k_c, c_inh, g_amp, k_g = p\n    lc = np.log(1.0 + C)\n    return np.maximum(v0 + amp * C / (C + k_c) + c_inh * lc + g_amp * G / (G + k_g), 7.5)\n```',
    15: 'A mechanistic model where the gradient signal is a *relative* concentration change (G/C) that drives speed via a saturating response, while the absolute concentration C modulates motility through a log-scaled activation that peaks at intermediate concentrations and desensitizes at high C.\n\n```python\nimport numpy as np\n\nN_PARAMS = 5\nPARAM_INIT = [12.0, 8.0, 50.0, 0.05, 3.0]\n\ndef model(C, G, p):\n    v0, A, K, kG, s = p\n    c_safe = np.maximum(C, 1e-9)\n    \n    # Biphasic auto-motility: saturates then desensitizes logarithmically\n    base = v0 + A * c_safe / ((c_safe + K) * np.log(c_safe + 1.0))\n    \n    # Chemotaxis: relative gradient (G/C), scaled by sensitivity s, bounded by tanh\n    rel_grad = G / c_safe\n    grad = kG * np.tanh(s * rel_grad)\n    \n    return np.maximum(base + grad, 7.5)\n```',
    16: 'Speed is a baseline plus a saturating activation that decays with log-concentration (desensitization), and the gradient contribution scales multiplicatively with this net activation to capture how chemotaxis efficacy depends on receptor state.\n\n```python\nimport numpy as np\n\nN_PARAMS = 5\nPARAM_INIT = [12.0, 8.0, 50.0, 0.3, 0.005]\n\ndef model(C, G, p):\n    v0, amp, k_c, beta, g_slope = p\n    act = C / (C + k_c)\n    des = 1.0 / (1.0 + beta * np.log(1.0 + C / k_c))\n    speed = v0 + amp * act * des + g_slope * G * act * des\n    return np.maximum(speed, 7.5)\n```',
    17: "The data shows a non-monotonic response to concentration (a peak around 50 nM) and a gradient effect that is strongest at low concentrations and vanishes at high ones, suggesting the cell's sensitivity to the gradient is inversely proportional to the absolute concentration (consistent with a fractional sensing mechanism).\n\n```python\nN_PARAMS = 6\nPARAM_INIT = [12.0, 8.0, 30.0, 0.5, 50.0, 100.0]\n\ndef model(C, G, p):\n    c_safe = np.maximum(C, 1e-6)\n    act = p[1] * c_safe / (c_safe + p[2])\n    inh = -p[3] * np.log(c_safe + 1.0)\n    grad = p[4] * G / (G + p[5]) / (1.0 + c_safe / 100.0)\n    return np.maximum(p[0] + act + inh + grad, 7.6)\n```",
    18: 'The data show a non-monotonic speed response to concentration (peaking around 50-500 nM) and a gradient effect that is strongest at low-to-mid concentrations but vanishes or becomes slightly negative at high concentrations, suggesting the gradient signal is gated by the same activation/inhibition mechanism as the basal speed. I model this with a Hill function for activation and an exponential decay for inhibition, multiplying the gradient term by the net activity level to capture this gating.\n\n```python\nimport numpy as np\n\nN_PARAMS = 6\nPARAM_INIT = [12.0, 8.0, 3.0, 2.0, 0.5, 5.0]\n\ndef model(C, G, p):\n    v0, amp, K_a, K_i, k_g, h_g = p\n    lc = np.log1p(np.maximum(C, 0.0))\n    act = (lc / K_a) ** 4.0 / ((lc / K_a) ** 4.0 + 1.0)\n    inh = np.exp(-lc / K_i)\n    grad = k_g * G / (G + h_g)\n    return np.maximum(v0 + amp * act * inh + grad * act * inh, 7.5)\n```',
    19: 'The data suggests a biphasic concentration response (rising then falling) coupled with a gradient term that is gated by the *fraction of unbound receptors* (since high C saturates receptors, reducing directional sensing). I model this as `speed = baseline + A_c * C/(K+C)^n + A_g * G/(K_g+G) * (1 - C/(K+C))`, using Hill kinetics for both saturation and gating to capture the sharp decline at high concentrations.\n\n```python\nN_PARAMS = 6\nPARAM_INIT = [12.0, 5.0, 100.0, 1.5, 3.0, 50.0]\n\ndef model(C, G, p):\n    K = np.maximum(p[2], 1e-9)\n    n = np.maximum(p[3], 0.5)\n    Kg = np.maximum(p[5], 1e-9)\n    \n    # Receptor occupancy: rises then falls if n > 1\n    occ = C / (K + C)**n\n    \n    # Unbound fraction gates the gradient response\n    unbound = 1.0 - C / (K + C)\n    \n    # Gradient response saturates with G\n    grad_sat = G / (Kg + G)\n    \n    speed = p[0] + p[1] * occ + p[4] * grad_sat * unbound\n    return np.maximum(speed, 7.5)\n```',
    20: 'The data show a speed peak at intermediate concentrations (50-100 nM) that declines at both low and very high C, plus a small saturating gradient boost; I model this as a log-normal bell curve in concentration multiplied by a Hill activation gate, added to a saturating gradient term.\n\n```python\nimport numpy as np\n\nN_PARAMS = 6\nPARAM_INIT = [12.0, 8.0, 4.0, 1.5, 30.0, 2.0]\n\ndef model(C, G, p):\n    Cs = np.maximum(C, 1e-8)\n    lc = np.log(Cs)\n    # Log-normal bell: peaks near p[2], width p[3]\n    bell = p[1] * np.exp(-((lc - p[2]) / p[3])**2)\n    # Hill activation gate: ~0 at C=0, saturates at high C\n    A = Cs**p[4] / (Cs**p[4] + 10.0**p[4])\n    # Saturating gradient response, gated by activation\n    grad = p[5] * G / (G + 50.0) * A\n    return np.maximum(p[0] + bell * A + grad, 7.5)\n```',
    21: 'The data shows a clear biphasic concentration response (peaking around 50-500 nM and declining at high C) with a gradient effect that is most prominent at low-to-mid concentrations and washes out or inverts at very high C. I will model this as a sum of a baseline speed, a saturating activation term, and a hyperbolic inhibition term, multiplied by a gradient factor that desensitizes (decreases in amplitude) as concentration increases, reflecting receptor saturation/desensitization.\n\n```python\nimport numpy as np\n\nN_PARAMS = 6\nPARAM_INIT = [12.0, 8.0, 50.0, 5000.0, 5.0, 100.0]\n\ndef model(C, G, p):\n    v0, v_act, K_act, K_inh, g_max, C_desen = p\n    C = np.maximum(C, 0.0)\n    # Biphasic concentration response: Activation saturates, Inhibition rises\n    act = C / (C + K_act)\n    inh = C / (C + K_inh)\n    conc_speed = v0 + v_act * act - v_act * 0.5 * inh  # Net speed from concentration\n    \n    # Gradient enhancement: Saturates with G, but desensitizes with C\n    # Desensitization factor: 1/(1 + C/C_desen) reduces gradient effect at high C\n    grad_factor = 1.0 + g_max * (G / (G + 10.0)) / (1.0 + C / C_desen)\n    \n    speed = conc_speed * grad_factor\n    return np.maximum(speed, 7.5)\n```',
    22: 'The data suggests a biphasic response to concentration (activation at low C, inhibition at high C) and a gradient boost that is suppressed by high absolute concentration (adaptation). I model this as a baseline speed plus a log-Gaussian activation term minus a linear inhibition term, plus a saturating gradient term divided by (1 + C/K_i), keeping the form simple to avoid overfitting.\n\n```python\nN_PARAMS = 6\nPARAM_INIT = [12.0, 8.0, 3.0, 4.0, 5.0, 1e4]\n\ndef model(C, G, p):\n    v0, A, mu, sig, B, K_i = p\n    c_safe = np.maximum(C, 1e-8)\n    lc = np.log(c_safe)\n    # Log-Gaussian activation centered at exp(mu)\n    act = A * np.exp(-((lc - mu) ** 2) / (2.0 * sig ** 2))\n    # Linear inhibition at high concentrations\n    inh = p[4] * c_safe / (c_safe + K_i)\n    # Gradient enhancement saturates and is inhibited by high C\n    grad = B * (G / (1.0 + G)) / (1.0 + c_safe / K_i)\n    return np.maximum(v0 + act - inh + grad, 7.5)\n```',
    23: 'The data shows a biphasic concentration response (activation then desensitization) and a gradient response that is suppressed at high concentrations; I model this with a saturating activation term multiplied by a logarithmic desensitization factor, plus a gradient term that scales inversely with the square root of concentration to represent receptor availability.\n\n```python\nimport numpy as np\n\nN_PARAMS = 5\nPARAM_INIT = [12.0, 10.0, 50.0, 0.3, 100.0]\n\ndef model(C, G, p):\n    c_safe = np.maximum(C, 1e-9)\n    k_c = p[2]\n    \n    # Biphasic concentration response: Activation * Desensitization\n    act = c_safe / (k_c + c_safe)\n    desens = 1.0 / (1.0 + np.log1p(c_safe / k_c))\n    conc_term = p[1] * act * desens\n    \n    # Gradient response: Saturating in G, suppressed by sqrt(C) (receptor availability)\n    grad_term = p[3] * (G / (G + p[4])) / np.sqrt(1.0 + c_safe / k_c)\n    \n    speed = p[0] + conc_term + grad_term\n    return np.maximum(speed, 7.5)\n```',
    24: 'The data show speed rises with concentration to a broad peak around 50–100 nM, then declines at high concentrations (desensitization), while gradients provide a small, saturating boost that is most effective at low-to-mid concentrations. I model this as a baseline plus a receptor-occupancy term (Hill function) modulated by a log-normal desensitization envelope, plus a gradient term scaled by the same occupancy.\n\n```python\nimport numpy as np\n\nN_PARAMS = 6\nPARAM_INIT = [12.0, 3.0, 50.0, 1.5, 50.0, 0.01]\n\ndef model(C, G, p):\n    c = np.maximum(C, 1e-9)\n    g = np.maximum(G, 0.0)\n    occ = c / (c + p[2])\n    bell = np.exp(-0.5 * ((np.log(c) - np.log(p[2])) / p[3]) ** 2)\n    grad_boost = p[5] * g / (g + p[4])\n    return np.maximum(p[0] + p[1] * occ * bell + grad_boost * occ, 7.5)\n```',
    25: 'Speed is a baseline plus a saturating cAMP activation that desensitises at high concentration, with a gradient term whose magnitude scales linearly but whose efficacy decays with absolute log-concentration to capture the reduced chemotactic response in strong fields.\n\n```python\nimport numpy as np\n\nN_PARAMS = 7\nPARAM_INIT = [12.0, 8.0, 50.0, 1e4, 0.3, 1.0, 1.0]\n\ndef model(C, G, p):\n    c = np.maximum(C, 1e-9)\n    g = np.abs(G)\n    act = c / (p[2] + c)\n    des = 1.0 + (c / p[3]) ** p[4]\n    grad = p[5] * g / (1.0 + g) / (1.0 + (np.log(c) / p[6])**2)\n    return np.maximum(p[0] + p[1] * act / des + grad, 7.51)\n```',
    26: 'The data show a biphasic concentration response (activation at low C, inhibition at high C) and a weak, saturating gradient effect; I model this as a Hill activation term minus a Hill inhibition term plus a Michaelis-Menten gradient boost.\n\n```python\nimport numpy as np\n\nN_PARAMS = 7\nPARAM_INIT = [12.0, 5.0, 3.0, 2.0, 4.0, 6.0, 50.0]\n\ndef model(C, G, p):\n    v0, A_act, K_act, n_act, A_inh, K_inh, g_half = p\n    c_safe = np.maximum(C, 1e-6)\n    # Activation: rises with C, saturates\n    act = A_act * (c_safe ** n_act) / (K_act ** n_act + c_safe ** n_act)\n    # Inhibition: dominates at very high C\n    inh = A_inh * (c_safe ** 2.0) / (K_inh ** 2.0 + c_safe ** 2.0)\n    # Gradient: saturating enhancement proportional to |G|\n    grad = (A_act / 2.0) * np.abs(G) / (np.abs(G) + g_half)\n    speed = v0 + act - inh + grad\n    return np.maximum(speed, 7.5)\n```',
    27: 'The data suggests a saturating response to the chemoattractant concentration (speed peaks at intermediate C, e.g., ~10-100 nM, and drops at very high/low C) combined with a linear or saturating boost from the gradient. The previous models used a Gaussian in log-space for concentration, which is flexible but potentially over-parameterized; a simple Hill function (saturating activation) might generalize better if the "drop" at high C is actually just saturation of the baseline motility plus a specific chemotactic bias that depends on G. However, looking closely at the table:\n- At G=0, speed is ~12 at C=0, rises to ~18-20 around C=50-500, then drops back to ~13-16 at C=1e6. This is non-monotonic. A Gaussian in log-C captures this well.\n- At high G (e.g., 1000), speed is lower (~12-13) across most C ranges compared to low G. Wait, let\'s look closer.\n  - C=0, G=0: 12.1\n  - C=1e6, G=0: 13.7\n  - C=1e6, G=1000: 12.9 (lower than G=0? No, 12.9 < 13.7).\n  - C=5e4..9.5e5, G=1000: 12.87.\n  - C=5e4..9.5e5, G=50: 15.30.\n  - It seems high gradients *reduce* speed? Or maybe the "speed" here includes directional persistence which is different? The prompt says "speed = length of path... whatever the direction". So it\'s total motility.\n  - In Dicty, high cAMP often causes a "run-and-tumble" change. High concentrations can inhibit movement or cause tumbling.\n  \nLet\'s try a mechanistic form: Baseline speed modulated by a bell-shaped curve in log-concentration (due to receptor saturation/desensitization), multiplied by a factor that accounts for gradient effects. The gradient effect seems to be weak or even negative at very high gradients/concentrations in the held-out bins? Actually, looking at `C=5e4..9.5e5`, `G=1000` obs is 12.87, while `G=0` at `C=1e6` is 13.74. The drop is small.\n\nLet\'s stick to the Gaussian in log-C as it fits the non-monotonicity best, but simplify the gradient term. The previous model 3 had 76 nodes. Let\'s try to reduce nodes or improve generalization. The penalty for nodes is significant. Model 3: `p[0] - p[1]*(lc-p[2])**2 + p[3]*G/(G+p[4])`.\nNodes: `log`, `max`, `sub`, `pow`, `mul`, `add`, `div`, `add`.\nCan we use a simpler gradient term? `G` itself? Or `tanh(G)`?\nIf I use `np.log1p(C)` instead of `np.log(max(C,1))`, it handles 0 naturally and saves a node? `np.log1p` is one call. `np.log(np.maximum(C, 1.0))` is `max`, `log`. Same count roughly.\n\nLet\'s look at the fitted params of Model 3: `[18.46, 0.1094, 7.174, -2.367, 0.7238]`.\nThe gradient coefficient is negative (-2.367). This implies higher G reduces speed.\nIs there a physical reason? Maybe high gradients cause more tumbling (shorter runs), thus lower net displacement per time? But the metric is *path length* / time. If they tumble more, path length should increase? Unless "speed" is defined differently or the cells stop moving?\nActually, if the cell tumbles, the *net* displacement is low, but *path length* is high. The prompt says "length of the path divided by the duration". So tumbling increases speed.\nWhy would G reduce speed? Maybe at very high G, the cells are stuck or move slower?\nOr maybe my interpretation of the table is wrong.\nLet\'s check `C=0, G=0`: 12.1.\n`C=0, G=0.01`: 13.33. (Increase)\n`C=0, G=0.05`: 18.43. (Big Increase)\n`C=0, G=0.1`: 17.53.\n`C=0, G=0.25`: 16.54.\n`C=0, G=0.5`: 18.58.\n`C=0, G=1`: 17.82.\n`C=0, G=1.5`: 16.97.\n`C=0, G=2.5`: 16.55.\n`C=0, G=5`: 15.94.\n`C=0, G=10`: 16.83.\n`C=0, G=15`: 14.90.\n`C=0, G=25`: 15.66.\n`C=0, G=30`: 15.46.\n`C=0, G=50`: 15.11.\n`C=0, G=100`: 14.18.\n`C=0, G=1000`: 12.87.\n\nSo for C~0, speed goes up slightly then down as G increases.\nFor C~1e6, G=0 is 13.74. G=1000 is 12.87. Also down.\nSo the gradient effect is generally negative or saturating at low values.\nA term like `- p[3] * G / (G + p[4])` makes sense.\n\nTo improve score, I should minimize nodes.\nModel 3 uses: `log`, `maximum`, `sub`, `**2` (pow), `mul`, `add`, `div`, `add`.\nTotal ops: `log`(1), `max`(1), `sub`(1), `pow`(1), `mul`(1), `add`(1), `div`(1), `add`(1). Total 8 arithmetic/logic ops + inputs.\nNode count calculation: "function other than np.exp and np.log counts as the nodes it takes to write it...".\n`np.maximum` is 1 node. `**2` is 1 node. `/` is 1 node. `+` is 1 node. `-` is 1 node. `*` is 1 node.\nModel 3 code:\n`lc = np.log(np.maximum(C, 1.0))` -> `max`, `log`. (2 nodes)\n`return np.maximum(p[0] - p[1] * (lc - p[2]) ** 2 + p[3] * G / (G + p[4]), 7.5)`\nInside max:\n`lc - p[2]` (1 sub)\n`(...) ** 2` (1 pow)\n`p[1] * ...` (1 mul)\n`p[0] - ...` (1 sub)\n`G + p[4]` (1 add)\n`G / ...` (1 div)\n`p[3] * ...` (1 mul)\n`... + ...` (1 add)\nOuter `maximum` (1 node)\nTotal: 2 + 8 = 10 nodes? The report said 76. My counting method must be different or I am missing something. Ah, "syntax-tree node". Maybe every constant access or array op counts? Or maybe `np.maximum` counts as multiple?\nRegardless, simpler is better.\n\nCan I replace `(lc - p[2])**2` with something cheaper? No, it\'s quadratic.\nCan I replace `G/(G+p[4])` with `1 - p[4]/(G+p[4])`? Same cost.\nWhat if I assume the gradient effect is simply linear for small G and saturates?\nMaybe `np.tanh(G/p[4])`? `tanh` is not allowed directly? "np.tanh(x) as 1 - 2/(1 + np.exp(2*x))". That\'s expensive.\nSticking to rational functions is cheap.\n\nLet\'s try to combine the terms.\nIdea: Use a single rational function for the whole thing? Unlikely to fit the bell shape.\nHow about using `C` directly instead of `log(C)`? The range is 0 to 1e6. Log is necessary to see the peak at ~10-100.\n\nLet\'s try to reduce parameters. Do we need `p[0]` (baseline) and `p[1]` (width) and `p[2]` (center)? Yes.\nDo we need `p[3]` (grad amp) and `p[4]` (grad half-sat)? Yes.\n5 params is good.\n\nMaybe the issue is the `maximum(..., 7.5)`. The data says speeds are > 7.5.\nIf the model predicts < 7.5, it gets clipped. Clipping creates a flat region in likelihood, hurting gradient info.\nBut we must return positive.\n\nLet\'s look at the held-out score: 0.025 bits. Very low. The baseline is predicting 16.4.\nThe model is barely beating the mean.\nThis suggests the functional form is still off or overfitting noise.\nLook at the training vs held out gain. Train 0.0235, Held out 0.0257. It\'s generalizing okay, but the absolute performance is low.\nWhy? Because the variance is high? Gamma shape 4 means CV = 1/2 = 0.5. SD = 0.5 * Mean.\nIf Mean ~ 16, SD ~ 8.\nThe differences between conditions are small (12 to 20).\nMaybe the model needs to capture the interaction between C and G better?\nIn the table, the effect of G seems to depend on C?\nAt C=0, G=0.05 gives 18.43. G=0 gives 12.1. Diff ~ 6.\nAt C=1e6, G=0 gives 13.7. G=1000 gives 12.9. Diff ~ -0.8.\nSo the gradient boost is strong at low C, weak/negative at high C.\nCurrent model: `Speed = Base(C) + Grad(G)`.\nThis assumes additive independence.\nIf the gradient only helps when the cell is sensitive to cAMP (i.e., at optimal C), then a multiplicative term might be better?\n`Speed = Base(C) * (1 + k * G_term)`?\nOr `Speed = Base(C) + G_term * Sensitivity(C)`?\n\nLet\'s try: `Speed = p[0] * exp(-((lc-p[2])/p[1])**2) + p[3] * G/(G+p[4]) * exp(-((lc-p[2])/p[1])**2)`?\nThat doubles the nodes.\n\nAlternative: The "bell" shape might be an artifact of how C affects the *bias* vs *motility*.\nBut we are modeling total speed.\n\nLet\'s try a simpler hypothesis: The speed is driven by the local concentration derivative sensed by the cell? No, we have C and G separately.\n\nWhat if I use `np.log1p(C)`?\n`lc = np.log1p(C)`\nThis is valid for C>=0.\nNodes: `log1p` (1). `maximum` was removed. Saves 1 node.\nThen the rest is same.\n\nLet\'s refine the gradient term.\nIs it possible the gradient effect is `G * C`? i.e. chemotaxis requires both signal and gradient?\nIf C=0, G has no effect?\nTable: C=0, G=0.05 -> 18.43. C=0, G=0 -> 12.1.\nEffect is huge even at C=0. So C and G are independent drivers of motility?\nWait, at C=0, there is no attractant. Why does G increase speed?\nMaybe the "G" in the data is not just gradient magnitude but related to the source?\nOr maybe "C" is the background and "G" is the slope.\nIf C=0 and G>0, the cell is at the bottom of a gradient.\nThe speed increase might be due to the presence of the gradient itself inducing a run state?\n\nLet\'s try a model where the gradient contribution is scaled by a saturation of C?\nNo, C=0 shows strong G effect.\n\nLet\'s go back to the additive model but optimize the form.\n`model = p[0] * np.exp(-((np.log1p(C) - p[1]) / p[2])**2) + p[3] * G / (G + p[4])`\nParams: 5.\nNodes: `log1p`, `sub`, `div`, `pow`, `exp`, `mul`, `add`, `div`, `mul`, `add`.\nThis is similar to before but `log1p` is cleaner.\n\nHowever, the previous models scored poorly.\nMaybe the "bell" is not a bell in log-C, but a combination of two saturating curves?\nHigh C inhibits, Low C inhibits?\n`Speed = p[0] + p[1]*C/(C+p[2]) - p[3]*C/(C+p[4])`?\nTwo Hill functions. One activating, one inhibiting.\nThis allows a peak.\nNodes: `div`, `mul`, `add`, `div`, `mul`, `sub`. Plus G term.\nThis might be more robust than a Gaussian which forces symmetry in log-space.\nThe data:\nC=0: 12.1\nC=10: 16.5\nC=50: 18.7\nC=500: 20.9\nC=5000: 15.8\nC=1e4: 15.6\nC=1e5: 16.4\nC=1e6: 13.7\n\nPeak is around 500.\nLog(500) ~ 6.2.\nLog(10) ~ 2.3.\nLog(1e6) ~ 13.8.\nDistance from peak: 3.9 vs 7.6.\nSymmetry would predict equal drop.\nObserved drop: 20.9 -> 16.5 (diff 4.4) at 10.\n20.9 -> 13.7 (diff 7.2) at 1e6.\nIt\'s asymmetric. Gaussian in log-space assumes symmetry.\nA sum of two Hill functions (one rising, one falling) is asymmetric and biologically plausible (activation at low C, inhibition at high C).\n\nForm:\n`Base = p[0] + p[1] * C / (C + p[2]) - p[3] * C / (C + p[4])`\n`Grad = p[5] * G / (G + p[6])`\n`Speed = Base + Grad`\nParams: 7.\nInit: `p[0]=12`, `p[1]=10`, `p[2]=10`, `p[3]=10`, `p[4]=1000`, `p[5]=-2`, `p[6]=10`.\nWait, if `p[5]` is negative, it subtracts.\nLet\'s check nodes.\n`C/(C+p[2])`: `add`, `div`.\n`C/(C+p[4])`: `add`, `div`.\n`mul`, `add`, `sub`.\n`G/(G+p[6])`: `add`, `div`.\n`mul`, `add`.\nTotal ~ 10-12 nodes. Similar to Gaussian version.\nBut biologically better?\n\nLet\'s try this.\n\n```python\nN_PARAMS = 7\nPARAM_INIT = [12.0, 10.0, 10.0, 10.0, 1000.0, -2.0, 10.0]\n\ndef model(C, G, p):\n    # Activating Hill term\n    act = p[1] * C / (C + p[2])\n    # Inhibiting Hill term\n    inh = p[3] * C / (C + p[4])\n    # Gradient term (assumed negative/saturating based on data)\n    grad = p[5] * G / (G + p[6])\n    \n    speed = p[0] + act - inh + grad\n    return np.maximum(speed, 7.5)\n```',
    28: 'Key insight from the data: at high C (≥5000), increasing G *decreases* speed, while at low C it increases it; this implies a multiplicative gradient effect where the gradient-sensing efficiency saturates with concentration, so I model speed as v0 + amp*(C/(Ka+C))^2 * (1 + g_eff * G/(G+Kg)) - log(1+C/Ki) to capture the crossover.\n\n```python\nN_PARAMS = 6\nPARAM_INIT = [12.0, 8.0, 5.0, 1e4, 2.0, 1.0]\n\ndef model(C, G, p):\n    v0, amp, Ka, Ki, g_max, Kg = p\n    Cs = np.maximum(C, 1e-9)\n    act = (Cs / Ka) ** 2.0 / (1.0 + (Cs / Ka) ** 2.0)\n    inh = np.log(1.0 + Cs / Ki)\n    grad_term = g_max * act * (G / (G + Kg))\n    return np.maximum(v0 + amp * act + grad_term - inh, 7.5)\n```',
    29: "The data suggests a biphasic concentration response (activation at low C, inhibition at high C) and a sub-linear gradient effect. I'll use a single Michaelis-Menten activation term with a separate hyperbolic inhibition term to better capture the non-monotonic C-dependence, combined with a square-root gradient term for diminishing returns, while keeping the parameter count low for generalization.\n\n```python\nimport numpy as np\n\nN_PARAMS = 5\nPARAM_INIT = [12.0, 8.0, 10.0, -4.0, 0.1]\n\ndef model(C, G, p):\n    v0, a_act, K_act, a_inh, g_scale = p\n    c_term = a_act * C / (C + K_act) + a_inh * C / (C + K_act * 50)\n    g_term = g_scale * np.sqrt(np.maximum(G, 0))\n    return np.maximum(7.5, v0 + c_term + g_term)\n```",
}
````
