## Supplemental file 1 for "Understanding chemotaxis through AI-guided equation discovery from quantitative experimental data": S4_pysr_speed.py

```
"""S4 Table as Python: PySR equations for speed.

split_<r>(C, G) gives the predicted speed (um/min) of split r (30 splits: 0-29); C is the concentration in nM, G the
gradient in nM/um, both NumPy arrays (or numbers). Each function holds the program exactly as it was written,
called with its fitted constants p.
"""
import math

import numpy as np


def split_0(C, G):
    """Split 0: the PySR's final equation, its code as written, with the constants fitted on this split's training bins."""
    p = np.array([-16.54751193007497, 0.004218577212864632, 0.0043979035442594195, 0.006947215475043031, 1.2715917434155402, 12.022792200140854, 14.807672865177786, 16.391841514282742])

    # PySR retracked30_speed_x1 on split 0 (rows in /home/dver/Documents/chemoeqmaster/chemoeqprimitive/data_retracked30, bins weighted equal): best hall-of-fame program by val score
    # score 0.021928 (val gain 0.024028 minus penalty), train gain 0.026658 bits/bin
    # 8 parameters, 130 syntax-tree nodes (chemoeq count)
    # equation (constants fitted on train): speed = (tanh((C - (G - (C - 1*14.807672865177786)))*(-G*G - (C*0.004218577212864632 - 1*0.006947215475043031) + 16.391841514282742)) - tanh(-C + G*G*0.0043979035442594195*G - 1*(-16.54751193007497)) + 12.022792200140854)*1.2715917434155402


    def model(C, G, p):
        return p[4]*(p[5] + np.tanh((2*C - G - p[6])*(-C*p[1] - G*G + p[3] + p[7])) + np.tanh(C - G**3*p[2] + p[0]))

    return model(C, G, p)


def split_1(C, G):
    """Split 1: the PySR's final equation, its code as written, with the constants fitted on this split's training bins."""
    p = np.array([0.033168542307228266, 12.237823398949878, 123.1765618356373, 13.165219725489555, 35.80352257743955])

    # PySR retracked30_speed_x1 on split 1 (rows in /home/dver/Documents/chemoeqmaster/chemoeqprimitive/data_retracked30, bins weighted equal): best hall-of-fame program by val score
    # score 0.030970 (val gain 0.032420 minus penalty), train gain 0.024207 bits/bin
    # 5 parameters, 95 syntax-tree nodes (chemoeq count)
    # equation (constants fitted on train): speed = 12.237823398949878 + 35.803522577439554*tanh(0.033168542307228266*C)/log(C + G*(G + 13.165219725489555)*(G + 123.1765618356373) + 2*G + 13.165219725489555)


    def model(C, G, p):
        return p[1] + p[4]*np.tanh(C*p[0])/np.log(C + G*(G + p[2])*(G + p[3]) + 2*G + p[3])

    return model(C, G, p)


def split_2(C, G):
    """Split 2: the PySR's final equation, its code as written, with the constants fitted on this split's training bins."""
    p = np.array([-1.590200865239081, -10715672.392136084, 0.5275749253399916, 1.5790202975264818, 117.92082821314733, 1175.9471895127085, 21.265021337035957, 31.27740456815353])

    # PySR retracked30_speed_x1 on split 2 (rows in /home/dver/Documents/chemoeqmaster/chemoeqprimitive/data_retracked30, bins weighted equal): best hall-of-fame program by val score
    # score 0.021609 (val gain 0.023469 minus penalty), train gain 0.031183 bits/bin
    # 8 parameters, 106 syntax-tree nodes (chemoeq count)
    # equation (constants fitted on train): speed = log(C + (C*(C + G) + 31.27740456815353)/(C - 10715672.392136084*G + 1.5790202975264818)) - 1.590200865239081*log(C + 117.92082821314733*G + 1175.9471895127086/(C + 0.5275749253399916)) + 21.265021337035957


    def model(C, G, p):
        return p[0]*np.log(C + G*p[4] + p[5]/(C + p[2])) + p[6] + np.log(C + (C*(C + G) + p[7])/(C + G*p[1] + p[3]))

    return model(C, G, p)


def split_3(C, G):
    """Split 3: the PySR's final equation, its code as written, with the constants fitted on this split's training bins."""
    p = np.array([-15.088912020085797, 9.11402929070744, 9.177011476612273])

    # PySR retracked30_speed_x1 on split 3 (rows in /home/dver/Documents/chemoeqmaster/chemoeqprimitive/data_retracked30, bins weighted equal): best hall-of-fame program by val score
    # score 0.019704 (val gain 0.021674 minus penalty), train gain 0.024338 bits/bin
    # 3 parameters, 167 syntax-tree nodes (chemoeq count)
    # equation (constants fitted on train): speed = tanh(C - G*G - 1*9.11402929070744) + tanh(C - G*G*(G + G)*(-C + C - C/(G - 1*9.177011476612273) + G*(G - 1*9.177011476612273)*(G + G - (-C + C - G*G - (G + G)))) + G - (9.11402929070744 - G)) - 1*(-15.088912020085797)


    def model(C, G, p):
        return -p[0] - np.tanh(-C + G*G + p[1]) + np.tanh(C - G**2*(G + G)*(-C/(G - p[2]) + G*(G - p[2])*(G + G - (-C + C - G*G - (G + G)))) + 2*G - p[1])

    return model(C, G, p)


def split_4(C, G):
    """Split 4: the PySR's final equation, its code as written, with the constants fitted on this split's training bins."""
    p = np.array([-580.3131384459689, -7.49241213445982, 1.6083479353990158, 15.622568241491347])

    # PySR retracked30_speed_x1 on split 4 (rows in /home/dver/Documents/chemoeqmaster/chemoeqprimitive/data_retracked30, bins weighted equal): best hall-of-fame program by val score
    # score 0.024105 (val gain 0.025565 minus penalty), train gain 0.027344 bits/bin
    # 4 parameters, 106 syntax-tree nodes (chemoeq count)
    # equation (constants fitted on train): speed = (tanh(-C + G*G - 1*(-580.3131384459689)) + 1.6083479353990158)*tanh(C - G*(G + (G + G)*(G + G)) - 7.49241213445982) + 15.622568241491347


    def model(C, G, p):
        return p[3] + (p[2] - np.tanh(C - G*G + p[0]))*np.tanh(C - G*(G + (G + G)*(G + G)) + p[1])

    return model(C, G, p)


def split_5(C, G):
    """Split 5: the PySR's final equation, its code as written, with the constants fitted on this split's training bins."""
    p = np.array([-25.470377157831873, -37.76138400915251, 15.400182335814025, 15.744946955382064, 5.491844070518083])

    # PySR retracked30_speed_x1 on split 5 (rows in /home/dver/Documents/chemoeqmaster/chemoeqprimitive/data_retracked30, bins weighted equal): best hall-of-fame program by val score
    # score 0.017340 (val gain 0.018690 minus penalty), train gain 0.021688 bits/bin
    # 5 parameters, 85 syntax-tree nodes (chemoeq count)
    # equation (constants fitted on train): speed = -tanh((C - 25.470377157831873)*(C/15.400182335814025 - 37.76138400915251)) - tanh(5.491844070518083 - C) + 15.744946955382064


    def model(C, G, p):
        return p[3] - np.tanh((C + p[0])*(C/p[2] + p[1])) + np.tanh(C - p[4])

    return model(C, G, p)


def split_6(C, G):
    """Split 6: the PySR's final equation, its code as written, with the constants fitted on this split's training bins."""
    p = np.array([-0.44640274658806134, -3.9246621531034367, 0.07625470962198237, 16.671726857851294, 24.57590470947558, 4.211593253350049, 54.298511111823075])

    # PySR retracked30_speed_x1 on split 6 (rows in /home/dver/Documents/chemoeqmaster/chemoeqprimitive/data_retracked30, bins weighted equal): best hall-of-fame program by val score
    # score 0.026303 (val gain 0.028203 minus penalty), train gain 0.028566 bits/bin
    # 7 parameters, 120 syntax-tree nodes (chemoeq count)
    # equation (constants fitted on train): speed = G/(-G - 3.9246621531034367) - tanh((-G - (54.298511111823075 - 0.07625470962198237*C)/(G*G - 1*54.298511111823075) + 4.211593253350049)*(-0.44640274658806134)) + 16.671726857851294 + 24.57590470947558/(-C - 3.9246621531034367)


    def model(C, G, p):
        return G/(-G + p[1]) + p[3] + p[4]/(-C + p[1]) - np.tanh(p[0]*(-G + p[5] - (-C*p[2] + p[6])/(G*G - p[6])))

    return model(C, G, p)


def split_7(C, G):
    """Split 7: the PySR's final equation, its code as written, with the constants fitted on this split's training bins."""
    p = np.array([-0.00029597504597502606, 0.0009126354578376017, 0.4410036664072683, 2.5492003692705008, 4.743489051443914, 9.598731653236285])

    # PySR retracked30_speed_x1 on split 7 (rows in /home/dver/Documents/chemoeqmaster/chemoeqprimitive/data_retracked30, bins weighted equal): best hall-of-fame program by val score
    # score 0.022921 (val gain 0.024681 minus penalty), train gain 0.030298 bits/bin
    # 6 parameters, 116 syntax-tree nodes (chemoeq count)
    # equation (constants fitted on train): speed = (exp((-(-0.00029597504597502606)*0.0009126354578376017*C*C + G)*(-G + G - 1*0.4410036664072683)) + tanh(C - 1*9.598731653236285) + 4.743489051443914)*2.5492003692705008 + tanh(C - G*G)


    def model(C, G, p):
        return p[3]*(p[4] + np.tanh(C - p[5]) + np.exp(-p[2]*(-C**2*p[0]*p[1] + G))) + np.tanh(C - G*G)

    return model(C, G, p)


def split_8(C, G):
    """Split 8: the PySR's final equation, its code as written, with the constants fitted on this split's training bins."""
    p = np.array([-1.9282242600136088, -15.179185456399095, -18.828879679280867, -5.504473012864521, 18.856644857260775, 37.05601570179921])

    # PySR retracked30_speed_x1 on split 8 (rows in /home/dver/Documents/chemoeqmaster/chemoeqprimitive/data_retracked30, bins weighted equal): best hall-of-fame program by val score
    # score 0.024061 (val gain 0.026111 minus penalty), train gain 0.021496 bits/bin
    # 6 parameters, 145 syntax-tree nodes (chemoeq count)
    # equation (constants fitted on train): speed = (G*G - (-((C - (-C - C - C - C + G))/(-G - 1.9282242600136088) - 1*(-18.828879679280867)) + (-C - C + G)/(-G - G + 18.856644857260775)))/(-C - 5.504473012864521 + (-C - C - C - C + G)/(37.05601570179921 - C)) - 1*(-15.179185456399095)


    def model(C, G, p):
        return -p[1] + (G*G - p[2] + (C - (-C - C - C - C + G))/(-G + p[0]) - (-C - C + G)/(-2*G + p[4]))/(-C + p[3] + (-C - C - C - C + G)/(-C + p[5]))

    return model(C, G, p)


def split_9(C, G):
    """Split 9: the PySR's final equation, its code as written, with the constants fitted on this split's training bins."""
    p = np.array([0.06836273122584478, 0.09229805079434511, 2.0416342963325826, 5.2076604086273965, 62.949054589137816])

    # PySR retracked30_speed_x1 on split 9 (rows in /home/dver/Documents/chemoeqmaster/chemoeqprimitive/data_retracked30, bins weighted equal): best hall-of-fame program by val score
    # score 0.026793 (val gain 0.028463 minus penalty), train gain 0.026445 bits/bin
    # 5 parameters, 117 syntax-tree nodes (chemoeq count)
    # equation (constants fitted on train): speed = (tanh(C*0.06836273122584478) + 2.0416342963325826)*5.2076604086273965 + tanh(0.09229805079434511*C - G*G) - tanh(0.09229805079434511*C - (-G + G + 62.949054589137816))


    def model(C, G, p):
        return p[3]*(p[2] + np.tanh(C*p[0])) - np.tanh(C*p[1] - p[4]) + np.tanh(C*p[1] - G*G)

    return model(C, G, p)


def split_10(C, G):
    """Split 10: the PySR's final equation, its code as written, with the constants fitted on this split's training bins."""
    p = np.array([1.1953332305713433, 1.6994234166817712, 1.8415987745167643, 11.749803862467768, 11.84411623416515, 14.827632021322179, 14.876243575277602, 14.885342126596907, 14.901346999887359, 16.41452709894985, 7.031538992939112])

    # PySR retracked30_speed_x1 on split 10 (rows in /home/dver/Documents/chemoeqmaster/chemoeqprimitive/data_retracked30, bins weighted equal): best hall-of-fame program by val score
    # score 0.023011 (val gain 0.025311 minus penalty), train gain 0.034125 bits/bin
    # 11 parameters, 120 syntax-tree nodes (chemoeq count)
    # equation (constants fitted on train): speed = (C + C + (C*14.827632021322179 + C*16.41452709894985/(G/((1.8415987745167643/(C + 14.885342126596907))) + 1.1953332305713433))/(C/(11.84411623416515*14.876243575277602) + 7.031538992939112))*1.6994234166817712/(C + G*G + 14.901346999887359) + 11.749803862467768


    def model(C, G, p):
        return p[1]*(2*C + (C*p[5] + C*p[9]/(G*(C + p[7])/p[2] + p[0]))/(C/(p[4]*p[6]) + p[10]))/(C + G*G + p[8]) + p[3]

    return model(C, G, p)


def split_11(C, G):
    """Split 11: the PySR's final equation, its code as written, with the constants fitted on this split's training bins."""
    p = np.array([10.651535227603468, 14.60795339965865, 16.40472094128772, 50.614613458937086])

    # PySR retracked30_speed_x1 on split 11 (rows in /home/dver/Documents/chemoeqmaster/chemoeqprimitive/data_retracked30, bins weighted equal): best hall-of-fame program by val score
    # score 0.018459 (val gain 0.020249 minus penalty), train gain 0.025590 bits/bin
    # 4 parameters, 139 syntax-tree nodes (chemoeq count)
    # equation (constants fitted on train): speed = -(G/(16.40472094128772*50.614613458937086) + tanh(14.60795339965865*50.614613458937086/(16.40472094128772 - (C + C)))) + tanh(C) + tanh((16.40472094128772 - C)/(G - 1*10.651535227603468)) + 14.60795339965865


    def model(C, G, p):
        return -G/(p[2]*p[3]) + p[1] + np.tanh(C) + np.tanh((-C + p[2])/(G - p[0])) - np.tanh(p[1]*p[3]/(p[2] - (C + C)))

    return model(C, G, p)


def split_12(C, G):
    """Split 12: the PySR's final equation, its code as written, with the constants fitted on this split's training bins."""
    p = np.array([-0.6822336738706754, 0.1472971949285397, 15.782894642916201, 16.30137925320985, 16.736745659498116, 33.47349131899623])

    # PySR retracked30_speed_x1 on split 12 (rows in /home/dver/Documents/chemoeqmaster/chemoeqprimitive/data_retracked30, bins weighted equal): best hall-of-fame program by val score
    # score 0.022358 (val gain 0.024038 minus penalty), train gain 0.028101 bits/bin
    # 6 parameters, 108 syntax-tree nodes (chemoeq count)
    # equation (constants fitted on train): speed = 16.30137925320985 - (exp(C/((-0.6822336738706754)*16.736745659498116))/0.1472971949285397 - tanh(15.782894642916201 - G) - tanh(-C/16.30137925320985 - G + 33.47349131899623))


    def model(C, G, p):
        return p[3] - np.tanh(G - p[2]) - np.tanh(C/p[3] + G - p[5]) - np.exp(C/(p[0]*p[4]))/p[1]

    return model(C, G, p)


def split_13(C, G):
    """Split 13: the PySR's final equation, its code as written, with the constants fitted on this split's training bins."""
    p = np.array([-14.052986355843307, 11.759726054989407, 11.765585046800123, 5.029157150334276])

    # PySR retracked30_speed_x1 on split 13 (rows in /home/dver/Documents/chemoeqmaster/chemoeqprimitive/data_retracked30, bins weighted equal): best hall-of-fame program by val score
    # score 0.023852 (val gain 0.025512 minus penalty), train gain 0.020216 bits/bin
    # 4 parameters, 126 syntax-tree nodes (chemoeq count)
    # equation (constants fitted on train): speed = tanh(C) + tanh((11.765585046800123 - C)/(G - 1*11.759726054989407)) + tanh(C/(G - 1*5.029157150334276) - (G*G - (C - 1*5.029157150334276))) - 1*(-14.052986355843307)


    def model(C, G, p):
        return -p[0] + np.tanh(C) + np.tanh((-C + p[2])/(G - p[1])) + np.tanh(C + C/(G - p[3]) - G*G - p[3])

    return model(C, G, p)


def split_14(C, G):
    """Split 14: the PySR's final equation, its code as written, with the constants fitted on this split's training bins."""
    p = np.array([-104.1818191175599, -104.18442538692435, -104.18507447326976, -11.846659215128703, -2.886374788326623, 0.11023638020513295, 12.71675590851248, 15.730754877256972, 3.6680981723495205])

    # PySR retracked30_speed_x1 on split 14 (rows in /home/dver/Documents/chemoeqmaster/chemoeqprimitive/data_retracked30, bins weighted equal): best hall-of-fame program by val score
    # score 0.021332 (val gain 0.023682 minus penalty), train gain 0.029803 bits/bin
    # 9 parameters, 145 syntax-tree nodes (chemoeq count)
    # equation (constants fitted on train): speed = (3.6680981723495205 + tanh((G - (G - 1*(-104.1818191175599))*(G - 1*12.71675590851248))/(-C + (G - (-G - G + (C/0.11023638020513295 - 1*(-104.18442538692435))/(-C - C + 15.730754877256972)))*(-104.18507447326976)))*(-2.886374788326623))*tanh(C) - 1*(-11.846659215128703)


    def model(C, G, p):
        return -p[3] + (p[4]*np.tanh((G - (G - p[0])*(G - p[6]))/(-C + p[2]*(3*G - (C/p[5] - p[1])/(-2*C + p[7])))) + p[8])*np.tanh(C)

    return model(C, G, p)


def split_15(C, G):
    """Split 15: the PySR's final equation, its code as written, with the constants fitted on this split's training bins."""
    p = np.array([-0.00037821498129480543, -0.010928582040279577, -0.02920685481067179, -0.05132460285007544, -0.10881604153226768, -14.444304789727651, -14.458244716241621, 0.04874247141018385, 0.7293091951333707, 1.2449348621229068])

    # PySR retracked30_speed_x1 on split 15 (rows in /home/dver/Documents/chemoeqmaster/chemoeqprimitive/data_retracked30, bins weighted equal): best hall-of-fame program by val score
    # score 0.029152 (val gain 0.031362 minus penalty), train gain 0.027331 bits/bin
    # 10 parameters, 121 syntax-tree nodes (chemoeq count)
    # equation (constants fitted on train): speed = (exp((G - 0.02920685481067179)*(-14.458244716241621)) + exp(G*(-0.10881604153226768)))*(exp(0.7293091951333707 + C*(-0.00037821498129480543)) - exp(1.2449348621229068 + C*(-0.05132460285007544))) + exp(0.04874247141018385 + G*(-0.010928582040279577)) - 1*(-14.444304789727651)


    def model(C, G, p):
        return -p[5] + (np.exp(G*p[4]) + np.exp(p[6]*(G + p[2])))*(np.exp(C*p[0] + p[8]) - np.exp(C*p[3] + p[9])) + np.exp(G*p[1] + p[7])

    return model(C, G, p)


def split_16(C, G):
    """Split 16: the PySR's final equation, its code as written, with the constants fitted on this split's training bins."""
    p = np.array([-0.0019053275599225181, 0.0001339771895170733, 15.816993675151132, 16.05589406420693])

    # PySR retracked30_speed_x1 on split 16 (rows in /home/dver/Documents/chemoeqmaster/chemoeqprimitive/data_retracked30, bins weighted equal): best hall-of-fame program by val score
    # score 0.027017 (val gain 0.028787 minus penalty), train gain 0.024209 bits/bin
    # 4 parameters, 137 syntax-tree nodes (chemoeq count)
    # equation (constants fitted on train): speed = tanh(G - (C*C*0.0001339771895170733 + G*G*G + (15.816993675151132 - C)*15.816993675151132)) + tanh(C*(C*C*(-0.0019053275599225181) + C) - C + C - (G/0.0001339771895170733 + 15.816993675151132)) + 16.05589406420693


    def model(C, G, p):
        return p[3] - np.tanh(-C*(C**2*p[0] + C) + G/p[1] + p[2]) - np.tanh(C**2*p[1] - G + G*G*G + p[2]*(-C + p[2]))

    return model(C, G, p)


def split_17(C, G):
    """Split 17: the PySR's final equation, its code as written, with the constants fitted on this split's training bins."""
    p = np.array([11.872225977869498, 12.500077647717267, 15.238071004037836, 16639.361596174662, 522.5696738989465])

    # PySR retracked30_speed_x1 on split 17 (rows in /home/dver/Documents/chemoeqmaster/chemoeqprimitive/data_retracked30, bins weighted equal): best hall-of-fame program by val score
    # score 0.016819 (val gain 0.018909 minus penalty), train gain 0.031180 bits/bin
    # 5 parameters, 159 syntax-tree nodes (chemoeq count)
    # equation (constants fitted on train): speed = tanh((522.5696738989465 - C)*(C - (-C + G) - 1*12.500077647717267)) + tanh(C - 11.872225977869498*G*G - 1*12.500077647717267) + tanh(C*C - G*(C*G + 16639.361596174662) - 1*11.872225977869498) + 15.238071004037836


    def model(C, G, p):
        return p[2] + np.tanh((-C + p[4])*(C - p[1] - (-C + G))) - np.tanh(-C + G**2*p[0] + p[1]) - np.tanh(-C*C + G*(C*G + p[3]) + p[0])

    return model(C, G, p)


def split_18(C, G):
    """Split 18: the PySR's final equation, its code as written, with the constants fitted on this split's training bins."""
    p = np.array([0.00035268966078637803, 0.6186289105665422, 15.434790805965724, 15.554309478612701, 7.247565885142109])

    # PySR retracked30_speed_x1 on split 18 (rows in /home/dver/Documents/chemoeqmaster/chemoeqprimitive/data_retracked30, bins weighted equal): best hall-of-fame program by val score
    # score 0.030708 (val gain 0.032128 minus penalty), train gain 0.023937 bits/bin
    # 5 parameters, 92 syntax-tree nodes (chemoeq count)
    # equation (constants fitted on train): speed = 15.434790805965724 + (tanh(C - 1*7.247565885142109) + tanh(C - (C*C*0.00035268966078637803 + 15.554309478612701)))/(G + 0.6186289105665422)


    def model(C, G, p):
        return p[2] + (np.tanh(C - p[4]) - np.tanh(C**2*p[0] - C + p[3]))/(G + p[1])

    return model(C, G, p)


def split_19(C, G):
    """Split 19: the PySR's final equation, its code as written, with the constants fitted on this split's training bins."""
    p = np.array([-0.39011884701186916, -9.639844240366207, -9.649136515711938, 0.3342858840899443, 0.5484813517536293, 15.597292966728775, 44.19165982668852])

    # PySR retracked30_speed_x1 on split 19 (rows in /home/dver/Documents/chemoeqmaster/chemoeqprimitive/data_retracked30, bins weighted equal): best hall-of-fame program by val score
    # score 0.020807 (val gain 0.022687 minus penalty), train gain 0.025146 bits/bin
    # 7 parameters, 118 syntax-tree nodes (chemoeq count)
    # equation (constants fitted on train): speed = tanh((G + 44.19165982668852)/(((0.3342858840899443/(((G - 9.649136515711938)/(C/0.5484813517536293 - 9.639844240366207)))))*(((C - 9.649136515711938*0.5484813517536293)/(C - 9.639844240366207 - 1*0.3342858840899443)))))/(-0.39011884701186916) + 15.597292966728775


    def model(C, G, p):
        return p[5] + np.tanh((G + p[2])*(G + p[6])*(C + p[1] - p[3])/(p[3]*(C + p[2]*p[4])*(C/p[4] + p[1])))/p[0]

    return model(C, G, p)


def split_20(C, G):
    """Split 20: the PySR's final equation, its code as written, with the constants fitted on this split's training bins."""
    p = np.array([-0.45121590702188596, -0.5240460199520314, 0.6594207801252954, 0.6596772599983358, 0.9131469477989936, 1.5009914969599443, 1.916345964849094, 15.24589033884635])

    # PySR retracked30_speed_x1 on split 20 (rows in /home/dver/Documents/chemoeqmaster/chemoeqprimitive/data_retracked30, bins weighted equal): best hall-of-fame program by val score
    # score 0.025631 (val gain 0.027571 minus penalty), train gain 0.025489 bits/bin
    # 8 parameters, 114 syntax-tree nodes (chemoeq count)
    # equation (constants fitted on train): speed = exp(C*0.6594207801252954 - G + (-C + G + 1.916345964849094)*0.6596772599983358) - exp(C*0.9131469477989936 + G*(-C + G)*(G - 0.5240460199520314) - (C - 0.45121590702188596) + 1.5009914969599443) + 15.24589033884635


    def model(C, G, p):
        return p[7] + np.exp(C*p[2] - G + p[3]*(-C + G + p[6])) - np.exp(C*p[4] - C + G*(-C + G)*(G + p[1]) - p[0] + p[5])

    return model(C, G, p)


def split_21(C, G):
    """Split 21: the PySR's final equation, its code as written, with the constants fitted on this split's training bins."""
    p = np.array([0.0002884111746910594, 0.0031307081433280147, 0.36953765081438344, 14.677256218352882, 8.274678908427534])

    # PySR retracked30_speed_x1 on split 21 (rows in /home/dver/Documents/chemoeqmaster/chemoeqprimitive/data_retracked30, bins weighted equal): best hall-of-fame program by val score
    # score 0.027161 (val gain 0.028631 minus penalty), train gain 0.028722 bits/bin
    # 5 parameters, 97 syntax-tree nodes (chemoeq count)
    # equation (constants fitted on train): speed = -0.0031307081433280147*G + tanh(C) + 14.677256218352882 + tanh(C - 1*8.274678908427534)/(-0.0002884111746910594*C + G + 0.36953765081438344)


    def model(C, G, p):
        return -G*p[1] + p[3] + np.tanh(C) + np.tanh(C - p[4])/(-C*p[0] + G + p[2])

    return model(C, G, p)


def split_22(C, G):
    """Split 22: the PySR's final equation, its code as written, with the constants fitted on this split's training bins."""
    p = np.array([11.054440944277596, 12.892542868505645, 188.01114063460977, 6.4609219593862015, 6.490879117759819, 8.018828603932622, 8.026192671308571, 8.028643687062006, 8.246362490493555])

    # PySR retracked30_speed_x1 on split 22 (rows in /home/dver/Documents/chemoeqmaster/chemoeqprimitive/data_retracked30, bins weighted equal): best hall-of-fame program by val score
    # score 0.029853 (val gain 0.031843 minus penalty), train gain 0.025861 bits/bin
    # 9 parameters, 109 syntax-tree nodes (chemoeq count)
    # equation (constants fitted on train): speed = -C/(C + C*8.246362490493555/(C - (C + 11.054440944277596)) + G + G*6.460921959386202*G + 188.01114063460977) - (8.028643687062006 - 6.490879117759819*C)/(C + G*G*8.018828603932622 + 8.026192671308571) + 12.892542868505645


    def model(C, G, p):
        return -C/(C - C*p[8]/p[0] + G**2*p[3] + G + p[2]) + p[1] - (-C*p[4] + p[7])/(C + G**2*p[5] + p[6])

    return model(C, G, p)


def split_23(C, G):
    """Split 23: the PySR's final equation, its code as written, with the constants fitted on this split's training bins."""
    p = np.array([-15.302158905819036, -8.805599810229035, 2463.421178938511, 3262.0340198131585, 6.065338950639334])

    # PySR retracked30_speed_x1 on split 23 (rows in /home/dver/Documents/chemoeqmaster/chemoeqprimitive/data_retracked30, bins weighted equal): best hall-of-fame program by val score
    # score 0.020100 (val gain 0.022270 minus penalty), train gain 0.026282 bits/bin
    # 5 parameters, 167 syntax-tree nodes (chemoeq count)
    # equation (constants fitted on train): speed = log(3262.0340198131585 - 3*G) + tanh(C) - tanh(2*G) + tanh(C*(2463.421178938511 - C)) + tanh(C - 15.302158905819036) + tanh(C - 8.805599810229035) + 6.065338950639334


    def model(C, G, p):
        return p[4] + np.log(-3*G + p[3]) + np.tanh(C) - np.tanh(2*G) + np.tanh(C*(-C + p[2])) + np.tanh(C + p[0]) + np.tanh(C + p[1])

    return model(C, G, p)


def split_24(C, G):
    """Split 24: the PySR's final equation, its code as written, with the constants fitted on this split's training bins."""
    p = np.array([-13.286831059348094, -14.818803634372724, -19.427961100605792])

    # PySR retracked30_speed_x1 on split 24 (rows in /home/dver/Documents/chemoeqmaster/chemoeqprimitive/data_retracked30, bins weighted equal): best hall-of-fame program by val score
    # score 0.022761 (val gain 0.024611 minus penalty), train gain 0.022221 bits/bin
    # 3 parameters, 155 syntax-tree nodes (chemoeq count)
    # equation (constants fitted on train): speed = G - (G + tanh(G)) + tanh(G*(C - G*G)) + tanh(C + C - 19.42796110060579) + tanh(C + C - G*G*G*G + G - 13.286831059348094) - 1*(-14.818803634372724)


    def model(C, G, p):
        return G - p[1] - (G + np.tanh(G)) + np.tanh(G*(C - G*G)) + np.tanh(2*C + p[2]) + np.tanh(2*C - G*G*G*G + G + p[0])

    return model(C, G, p)


def split_25(C, G):
    """Split 25: the PySR's final equation, its code as written, with the constants fitted on this split's training bins."""
    p = np.array([-0.4004057807721723, -1.7633449968925712, -13.533720557116578, 0.23002285189781502, 16.499896957597784, 2.6457637568276158, 4.5402775470028685])

    # PySR retracked30_speed_x1 on split 25 (rows in /home/dver/Documents/chemoeqmaster/chemoeqprimitive/data_retracked30, bins weighted equal): best hall-of-fame program by val score
    # score 0.029708 (val gain 0.031348 minus penalty), train gain 0.024879 bits/bin
    # 7 parameters, 94 syntax-tree nodes (chemoeq count)
    # equation (constants fitted on train): speed = (C/(C + G*G - (C - 13.533720557116578)/(-C/((-13.533720557116578*16.499896957597784/(G - 0.4004057807721723))) + G - 1.7633449968925712 + 4.5402775470028685)) + 2.6457637568276158)/0.23002285189781502


    def model(C, G, p):
        return (C/(C + G*G - (C + p[2])/(-C*(G + p[0])/(p[2]*p[4]) + G + p[1] + p[6])) + p[5])/p[3]

    return model(C, G, p)


def split_26(C, G):
    """Split 26: the PySR's final equation, its code as written, with the constants fitted on this split's training bins."""
    p = np.array([-6.052307149452868, -9.864306713654601, 17.12664942814968, 7.580734949644757])

    # PySR retracked30_speed_x1 on split 26 (rows in /home/dver/Documents/chemoeqmaster/chemoeqprimitive/data_retracked30, bins weighted equal): best hall-of-fame program by val score
    # score 0.019094 (val gain 0.020324 minus penalty), train gain 0.020752 bits/bin
    # 4 parameters, 83 syntax-tree nodes (chemoeq count)
    # equation (constants fitted on train): speed = -log(G + 7.580734949644757) + tanh(C - 9.864306713654601) + tanh(C - 6.052307149452868) + 17.12664942814968


    def model(C, G, p):
        return p[2] - np.log(G + p[3]) + np.tanh(C + p[0]) + np.tanh(C + p[1])

    return model(C, G, p)


def split_27(C, G):
    """Split 27: the PySR's final equation, its code as written, with the constants fitted on this split's training bins."""
    p = np.array([-11.652194725864154, -13.678016176237001, -28.50462849125769, -3.0704094857726805, -6.1495420646825005, 0.0016812710710994493, 0.12684589107833688, 3.5354927311976208])

    # PySR retracked30_speed_x1 on split 27 (rows in /home/dver/Documents/chemoeqmaster/chemoeqprimitive/data_retracked30, bins weighted equal): best hall-of-fame program by val score
    # score 0.025528 (val gain 0.027428 minus penalty), train gain 0.026268 bits/bin
    # 8 parameters, 110 syntax-tree nodes (chemoeq count)
    # equation (constants fitted on train): speed = (tanh((C - 6.1495420646825005)*0.12684589107833688) - 13.678016176237001/(-G - 28.50462849125769))*3.5354927311976208 - (tanh(C*0.0016812710710994493 - 3.0704094857726805) - 11.652194725864154)


    def model(C, G, p):
        return -p[0] + p[7]*(p[1]/(-G + p[2]) + np.tanh(p[6]*(C + p[4]))) - np.tanh(C*p[5] + p[3])

    return model(C, G, p)


def split_28(C, G):
    """Split 28: the PySR's final equation, its code as written, with the constants fitted on this split's training bins."""
    p = np.array([-11.067359370267901, 0.0750721057852503, 0.17967887242657982, 1.0096468595046546, 23.413774475414844, 510.8472357657155, 510.84731667439365])

    # PySR retracked30_speed_x1 on split 28 (rows in /home/dver/Documents/chemoeqmaster/chemoeqprimitive/data_retracked30, bins weighted equal): best hall-of-fame program by val score
    # score 0.023734 (val gain 0.026014 minus penalty), train gain 0.029952 bits/bin
    # 7 parameters, 158 syntax-tree nodes (chemoeq count)
    # equation (constants fitted on train): speed = -(1.0096468595046546 - (-(-tanh(C*0.0750721057852503)/0.17967887242657982 + tanh((C + C)*(C/(C - 1*510.8472357657155) + G))) + tanh(-G - G + 23.413774475414844))) + tanh(510.84731667439365 - G) - 1*(-11.067359370267901)


    def model(C, G, p):
        return -p[0] - p[3] - np.tanh((C + C)*(C/(C - p[5]) + G)) - np.tanh(G - p[6]) - np.tanh(2*G - p[4]) + np.tanh(C*p[1])/p[2]

    return model(C, G, p)


def split_29(C, G):
    """Split 29: the PySR's final equation, its code as written, with the constants fitted on this split's training bins."""
    p = np.array([14.899144642616422, 1597.6499153444736, 22.48047354743381, 24.5998515866712, 7.263580876371199])

    # PySR retracked30_speed_x1 on split 29 (rows in /home/dver/Documents/chemoeqmaster/chemoeqprimitive/data_retracked30, bins weighted equal): best hall-of-fame program by val score
    # score 0.025108 (val gain 0.026328 minus penalty), train gain 0.026664 bits/bin
    # 5 parameters, 72 syntax-tree nodes (chemoeq count)
    # equation (constants fitted on train): speed = 14.899144642616422 + (C + C + C + C - G*(C + 1597.6499153444736)/24.5998515866712 - 1*22.48047354743381)/(C*C/1597.6499153444736 + C + 7.263580876371199)


    def model(C, G, p):
        return p[0] + (4*C - G*(C + p[1])/p[3] - p[2])/(C**2/p[1] + C + p[4])

    return model(C, G, p)


MODELS = {0: split_0, 1: split_1, 2: split_2, 3: split_3, 4: split_4, 5: split_5, 6: split_6, 7: split_7, 8: split_8, 9: split_9, 10: split_10, 11: split_11, 12: split_12, 13: split_13, 14: split_14, 15: split_15, 16: split_16, 17: split_17, 18: split_18, 19: split_19, 20: split_20, 21: split_21, 22: split_22, 23: split_23, 24: split_24, 25: split_25, 26: split_26, 27: split_27, 28: split_28, 29: split_29}
```
