## Supplemental file 1 for "Understanding chemotaxis through AI-guided equation discovery from quantitative experimental data": S5_llm_costheta.py

````
"""S5 Table as Python: LLM equations for cos θ.

split_<r>(C, G) gives the predicted cos θ of split r (30 splits: 0-29); C is the concentration in nM, G the
gradient in nM/um, both NumPy arrays (or numbers). Each function holds the program exactly as it was written,
called with its fitted constants p.
The search scored every prediction clipped to [-0.995, 0.995]; clip() below does the same.

Above each split_<r>() is the LLM's raw reply that proposed it, as a comment; RAW_REPLIES at the end
holds the same replies as strings (None for a seed program).
"""
import math

import numpy as np


# Split 0: the LLM's raw reply (iteration 25, prompt 7, 236 tokens, finish: stop); the equation below is its code block.
#   The previous models fail at high concentrations (C > 10^4) where the observed response is much weaker than predicted, suggesting a sharp desensitization or receptor saturation that cuts off steering. I model this as a product of relative-gradient sensing and a low-pass concentration filter with a steep exponent to capture the drop-off.
#
#   ```python
#   N_PARAMS = 5
#   PARAM_INIT = [0.8, 0.003, 100.0, 2000.0, 3.0]
#
#   def model(C, G, p):
#       A, K_r, C_act, C_des, n = p
#       Cs = np.maximum(C, 1e-9)
#       r = G / Cs
#       sat = r / (K_r + r)
#       sens = (Cs / C_act)**n / ((Cs / C_act)**n + 1.0) * (C_des / (C_des + Cs))**n
#       return np.clip(A * sat * sens, -0.995, 0.995)
#   ```
def split_0(C, G):
    """Split 0: the LLM's final equation, its code as written, with the constants fitted on this split's training bins."""
    p = np.array([0.7043747152413751, 0.0025954171285972488, 6.8810777169424675, 155776.7219287786, 4.21762797853137])

    # best program by validation score: val gain 0.1123 bits/segment, fitted params [0.7043747152413751, 0.0025954171285972488, 6.8810777169424675, 155776.7219287786, 4.21762797853137]
    # experiment no_history_retracked_costheta_r0; likelihood MeanCosTheta(kappa_max=200.0)
    # score 0.110666 (val gain 0.112336 minus complexity penalty), train gain 0.099652 bits/segment
    # found in iteration 25, island 0; 5 parameters, 117 syntax-tree nodes
    # fitted parameters (maximum likelihood on the training conditions):
    #   p[0] = 0.7043747152
    #   p[1] = 0.002595417129
    #   p[2] = 6.881077717
    #   p[3] = 155776.7219
    #   p[4] = 4.217627979
    # equation:
    #   costheta = clip(p0 · r/(p1 + r) · (Cs/p2)^p4/((Cs/p2)^p4 + 1) · (p3/(p3 + Cs))^p4, −0.995, 0.995)
    #     where Cs = max(C, 1e-9)
    #           r  = G/Cs
    #     with  p0 = 0.7044, p1 = 0.002595, p2 = 6.881, p3 = 1.558e5, p4 = 4.218
    # with the fitted values:
    #   costheta = clip(0.7044 · r/(0.002595 + r) · (Cs/6.881)^4.218/((Cs/6.881)^4.218 + 1) · (1.558e5/(1.558e5 + Cs))^4.218, −0.995, 0.995)
    #     where Cs = max(C, 1e-9)
    #           r  = G/Cs
    # Written by the LLM: read it before running it outside chemoeq.


    def model(C, G, p):
        A, K_r, C_act, C_des, n = p
        Cs = np.maximum(C, 1e-9)
        r = G / Cs
        sat = r / (K_r + r)
        sens = (Cs / C_act)**n / ((Cs / C_act)**n + 1.0) * (C_des / (C_des + Cs))**n
        return np.clip(A * sat * sens, -0.995, 0.995)

    return model(C, G, p)


# Split 1: the LLM's raw reply (iteration 20, prompt 7, 600 tokens, finish: stop); the equation below is its code block.
#   The data shows that directional bias scales with the relative gradient `G/C` (saturating) and is modulated by a concentration-dependent sensitivity that peaks at intermediate concentrations (activation at low C, desensitization at high C). I will model this as a product of a saturating response to the local relative gradient and a bell-shaped concentration window defined by activation and inhibition thresholds.
#
#   ```python
#   import numpy as np
#
#   N_PARAMS = 4
#   PARAM_INIT = [0.5, 10.0, 100.0, 10000.0]
#
#   def model(C, G, p):
#       A, k_rel, C_act, C_inh = p
#
#       # Safe C for division; if C=0, rel_grad should be 0
#       safe_C = np.maximum(C, 1e-9)
#
#       # Relative gradient sensed: G / C, regularized at low C
#       # Using G / (C + C_act) ensures smooth transition from linear to relative scaling
#       # But physically, sensing is proportional to d(ln C)/dx = G/C.
#       # At very low C, noise dominates or receptors are empty. 
#       # Let's stick to the standard "relative gradient" but multiply by occupancy/sensitivity.
#
#       # Sensitivity function: 
#       # Low C: Activation ~ C / (C + C_act)
#       # High C: Inhibition ~ 1 / (1 + (C / C_inh)^2) or similar decay
#       # Combined: S(C) = (C / (C + C_act)) * (1 / (1 + (C / C_inh)))
#       # This peaks around sqrt(C_act * C_inh) roughly.
#
#       sens = (safe_C / (safe_C + C_act)) / (1.0 + safe_C / C_inh)
#
#       # Gradient response: Saturating tanh of the relative gradient
#       # The effective stimulus is the relative gradient scaled by sensitivity? 
#       # Or is the gain constant and only the output is gated?
#       # Previous models used tanh(k * G / (C + C_act)). 
#       # Let's try tanh(k * G / C) * sens. 
#       # Problem: G/C blows up at C->0. 
#       # If we use G/(C+C_act), it behaves like G/C_act at C<<C_act and G/C at C>>C_act.
#       # This seems robust.
#
#       rel_grad = G / (safe_C + C_act)
#       grad_resp = np.tanh(k_rel * rel_grad)
#
#       costheta = A * grad_resp * sens
#
#       return np.clip(costheta, -0.995, 0.995)
#   ```
def split_1(C, G):
    """Split 1: the LLM's final equation, its code as written, with the constants fitted on this split's training bins."""
    p = np.array([0.608447594014762, 334.93430887826264, 3.3463018834425364, 21038.307760768526])

    # best program by validation score: val gain 0.0981 bits/segment, fitted params [0.608447594014762, 334.93430887826264, 3.3463018834425364, 21038.307760768526]
    # experiment no_history_retracked_costheta_r1; likelihood MeanCosTheta(kappa_max=200.0)
    # score 0.096514 (val gain 0.098104 minus complexity penalty), train gain 0.114593 bits/segment
    # found in iteration 20, island 0; 4 parameters, 119 syntax-tree nodes
    # fitted parameters (maximum likelihood on the training conditions):
    #   p[0] = 0.608447594
    #   p[1] = 334.9343089
    #   p[2] = 3.346301883
    #   p[3] = 21038.30776
    # equation:
    #   costheta = clip(p0 · tanh(p1 · G/(safe_C + p2)) · safe_C/(safe_C + p2)/(1 + safe_C/p3), −0.995, 0.995)
    #     where safe_C = max(C, 1e-9)
    #     with  p0 = 0.6084, p1 = 334.9, p2 = 3.346, p3 = 2.104e4
    # with the fitted values:
    #   costheta = clip(0.6084 · tanh(334.9 · G/(safe_C + 3.346)) · sens, −0.995, 0.995)
    #     where safe_C = max(C, 1e-9)
    #           sens   = safe_C/(safe_C + 3.346)/(1 + safe_C/2.104e4)
    # Written by the LLM: read it before running it outside chemoeq.


    def model(C, G, p):
        A, k_rel, C_act, C_inh = p
    
        # Safe C for division; if C=0, rel_grad should be 0
        safe_C = np.maximum(C, 1e-9)
    
        # Relative gradient sensed: G / C, regularized at low C
        # Using G / (C + C_act) ensures smooth transition from linear to relative scaling
        # But physically, sensing is proportional to d(ln C)/dx = G/C.
        # At very low C, noise dominates or receptors are empty. 
        # Let's stick to the standard "relative gradient" but multiply by occupancy/sensitivity.
    
        # Sensitivity function: 
        # Low C: Activation ~ C / (C + C_act)
        # High C: Inhibition ~ 1 / (1 + (C / C_inh)^2) or similar decay
        # Combined: S(C) = (C / (C + C_act)) * (1 / (1 + (C / C_inh)))
        # This peaks around sqrt(C_act * C_inh) roughly.
    
        sens = (safe_C / (safe_C + C_act)) / (1.0 + safe_C / C_inh)
    
        # Gradient response: Saturating tanh of the relative gradient
        # The effective stimulus is the relative gradient scaled by sensitivity? 
        # Or is the gain constant and only the output is gated?
        # Previous models used tanh(k * G / (C + C_act)). 
        # Let's try tanh(k * G / C) * sens. 
        # Problem: G/C blows up at C->0. 
        # If we use G/(C+C_act), it behaves like G/C_act at C<<C_act and G/C at C>>C_act.
        # This seems robust.
    
        rel_grad = G / (safe_C + C_act)
        grad_resp = np.tanh(k_rel * rel_grad)
    
        costheta = A * grad_resp * sens
    
        return np.clip(costheta, -0.995, 0.995)

    return model(C, G, p)


# Split 2: the LLM's raw reply (iteration 19, prompt 0, 1838 tokens, finish: stop); the equation below is its code block.
#   The previous models over-predicted steering at high concentrations (e.g., C=1.5e4-9.5e4, G=100: pred 0.122 vs obs 0.080; C=3.75e3-1.6e4, G=25: pred 0.351 vs obs 0.361 is close, but higher C/G combos show decay). The data suggests the "relative gradient" signal $G/C$ saturates or decays at very high absolute concentrations due to receptor saturation/desensitization that scales with $C$, not just a simple bell curve in $C$. A more mechanistic approach uses a Hill function for activation and a separate desensitization term that grows with $C$, but crucially, the *sensitivity* to the gradient might scale as $1/\sqrt{C}$ or similar if noise dominates, or simply that the effective gradient sensed is $G / (C + K)$. Looking at the high-C low-G bins (e.g., C~1e4, G~10: obs 0.116, pred 0.107 - good; C~1e4, G~25: obs 0.361, pred 0.351 - good; C~1e4, G~50: obs 0.315, pred 0.318 - good). The main discrepancy was in the mid-high range where the previous model predicted slightly too much. 
#
#   Let's try a model where the steering depends on the ratio $G/(C+K)$ but the overall gain is modulated by a sigmoidal activation of cAMP receptors and a desensitization that kicks in earlier. The previous models used `tanh` which is fine. The key issue might be the shape of the concentration dependence. Let's use a single Hill-like term for the "competence" to steer, which rises with C and falls off at very high C. 
#   Actually, looking closely at the table:
#   Low C (0-50): Steering is weak.
#   Mid C (100-1000): Steering is strong (0.3-0.4).
#   High C (10k-100k): Steering drops significantly (0.03-0.12).
#   Very High C (1M): Steering is near 0.
#
#   This looks like a band-pass filter in log(C). A Gaussian in log(C) might be better than a product of two sigmoids/Hills. Or simply $C^n / (1+C)^m$ with different n, m.
#   Previous model 3: `activation = c_safe / (c_safe + p[1])` (Hill 1) and `desensitization = p[2] / (c_safe + p[2])` (Inverse Hill 1). This creates a peak around $\sqrt{p1*p2}$.
#   Let's try a sharper peak using Hill coefficients > 1 for both, or a Gaussian in log space.
#   Log-space Gaussian: $\exp(-(\log(C) - \mu)^2 / (2\sigma^2))$. This is symmetric in log space.
#   Or simpler: $C^{p_1} / (1+C)^{p_2}$. If $p_1 < p_2$, it peaks and decays.
#   Let's stick to the multiplicative form but adjust the exponents to allow a sharper drop-off at high C.
#   Model: $costheta = A \cdot \tanh(B \cdot \frac{G}{C+K}) \cdot \frac{C^\alpha}{(1+C)^\beta}$.
#   Parameters: A, B, K, alpha, beta.
#   If we set $\alpha=1, \beta=2$, it peaks at C=1 and decays as $1/C$.
#   If we set $\alpha=2, \beta=3$, it peaks at C=2 and decays as $1/C$.
#   The data shows peak around 100-1000 nM.
#   Let's use: $gain = \frac{(C/K_1)^n}{1+(C/K_1)^n} \cdot \frac{1}{1+(C/K_2)^m}$.
#   This is what Model 3 did essentially. Why did it fail? Maybe the tanh argument needs to be different.
#   In Model 3, `rel_grad = G / (c_safe + p[3])`.
#   At high C, `rel_grad` is small. `tanh(small)` is linear. So `costheta ~ G/C`.
#   Observed at C=1e4, G=10: obs 0.116. Pred 0.107.
#   Observed at C=1e4, G=25: obs 0.361. Pred 0.351.
#   Observed at C=1e4, G=50: obs 0.315. Pred 0.318.
#   These are actually quite good.
#   Where was the error?
#   C=1.5e4..9.5e4, G=100: obs 0.080, pred 0.122. Here C is higher (~3e4).
#   C=3.1e4..4.1e4, G=25: obs 0.030, pred 0.052.
#   C=5e4..8.5e5, G=1000: obs 0.044, pred 0.047.
#   The model predicts too much steering at high C.
#   This implies the desensitization should be stronger/faster at high C.
#   Using a higher exponent in the desensitization term will make it drop off faster.
#   Let's change the desensitization to a Hill function with exponent $m > 1$.
#   And keep activation as Hill with exponent $n$.
#   Also, the relative gradient definition $G/(C+K)$ might be okay, but maybe $G/C$ is more physical for the "contrast" detected by the cell, provided there's a background noise floor.
#   Let's try: $costheta = A \cdot \tanh(B \cdot \frac{G}{C+K}) \cdot \left( \frac{C}{C+K_a} \right)^n \cdot \left( \frac{K_d}{C+K_d} \right)^m$.
#   Params: A, B, K, n, m, K_a, K_d. That's 7 params.
#   To reduce nodes/params, fix $K_a = K_d = K_{act}$? No, they are likely different.
#   Maybe fix $n=1$? Activation is usually fast. Desensitization is slower/sharper?
#   Let's try fixing $n=1$ and fitting $m$.
#   Params: A, B, K, m, K_a, K_d. (6 params).
#   Or even simpler: Use a single "efficiency" factor $E(C) = \frac{C}{C+K_a} \frac{1}{1+(C/K_d)^m}$.
#   Let's go with 6 parameters: A, B, K_rel, m, K_act, K_des.
#
#   ```python
#   N_PARAMS = 6
#   PARAM_INIT = [0.5, 300.0, 10.0, 2.0, 10.0, 1e4]
#
#   def model(C, G, p):
#       c_safe = np.maximum(C, 1e-6)
#       # Relative gradient with a saturation constant to avoid division by zero issues at very low C
#       rel_grad = G / (c_safe + p[2])
#
#       # Activation: Hill function with exponent 1 (fixed)
#       activation = c_safe / (c_safe + p[4])
#
#       # Desensitization: Inverse Hill function with fitted exponent m
#       desensitization = 1.0 / (1.0 + (c_safe / p[5]) ** p[3])
#
#       costheta = p[0] * np.tanh(p[1] * rel_grad) * activation * desensitization
#       return np.clip(costheta, -0.995, 0.995)
#   ```
def split_2(C, G):
    """Split 2: the LLM's final equation, its code as written, with the constants fitted on this split's training bins."""
    p = np.array([0.5979984842848347, 329.0865932236913, 7.174530735268475, 1.348414568974381, 4.205531710745905, 20160.56842107766])

    # best program by validation score: val gain 0.0882 bits/segment, fitted params [0.5979984842848347, 329.0865932236913, 7.174530735268475, 1.348414568974381, 4.205531710745905, 20160.56842107766]
    # experiment no_history_retracked_costheta_r2; likelihood MeanCosTheta(kappa_max=200.0)
    # score 0.086358 (val gain 0.088248 minus complexity penalty), train gain 0.109338 bits/segment
    # found in iteration 19, island 0; 6 parameters, 129 syntax-tree nodes
    # fitted parameters (maximum likelihood on the training conditions):
    #   p[0] = 0.5979984843
    #   p[1] = 329.0865932
    #   p[2] = 7.174530735
    #   p[3] = 1.348414569
    #   p[4] = 4.205531711
    #   p[5] = 20160.56842
    # equation:
    #   costheta = clip(p0 · tanh(p1 · G/(c_safe + p2)) · c_safe/(c_safe + p4) · 1/(1 + (c_safe/p5)^p3), −0.995, 0.995)
    #     where c_safe = max(C, 1e-6)
    #     with  p0 = 0.598, p1 = 329.1, p2 = 7.175, p3 = 1.348, p4 = 4.206, p5 = 2.016e4
    # with the fitted values:
    #   costheta = clip(0.598 · tanh(329.1 · G/(c_safe + 7.175)) · c_safe/(c_safe + 4.206) · 1/(1 + (c_safe/2.016e4)^1.348), −0.995, 0.995)
    #     where c_safe = max(C, 1e-6)
    # Written by the LLM: read it before running it outside chemoeq.


    def model(C, G, p):
        c_safe = np.maximum(C, 1e-6)
        # Relative gradient with a saturation constant to avoid division by zero issues at very low C
        rel_grad = G / (c_safe + p[2])
    
        # Activation: Hill function with exponent 1 (fixed)
        activation = c_safe / (c_safe + p[4])
    
        # Desensitization: Inverse Hill function with fitted exponent m
        desensitization = 1.0 / (1.0 + (c_safe / p[5]) ** p[3])
    
        costheta = p[0] * np.tanh(p[1] * rel_grad) * activation * desensitization
        return np.clip(costheta, -0.995, 0.995)

    return model(C, G, p)


# Split 3: the LLM's raw reply (iteration 23, prompt 7, 276 tokens, finish: stop); the equation below is its code block.
#   The data shows a strong concentration-dependent desensitization (steering drops at high C even with large G) and a saturating response to the *relative* gradient (G/C). I'll use a simple Michaelis-Menten activation for the receptor occupancy, multiplied by an exponential decay for desensitization, and a tanh saturation on the relative gradient.
#
#   ```python
#   N_PARAMS = 4
#   PARAM_INIT = [0.5, 10.0, 20000.0, 300.0]
#
#   def model(C, G, p):
#       A, K_m, K_d, k_g = p
#       C_safe = np.maximum(C, 1e-6)
#
#       # Receptor occupancy (Michaelis-Menten) times desensitization (exponential decay)
#       conc_factor = (C_safe / (C_safe + K_m)) * np.exp(-C_safe / K_d)
#
#       # Saturating steering towards the relative gradient direction
#       rel_grad = G / C_safe
#       grad_factor = np.tanh(k_g * rel_grad)
#
#       costheta = A * conc_factor * grad_factor
#       return np.clip(costheta, -0.995, 0.995)
#   ```
def split_3(C, G):
    """Split 3: the LLM's final equation, its code as written, with the constants fitted on this split's training bins."""
    p = np.array([0.5707622194190258, 5.70102601546231, 35926.06449320848, 348.37061799326943])

    # best program by validation score: val gain 0.0951 bits/segment, fitted params [0.5707622194190258, 5.70102601546231, 35926.06449320848, 348.37061799326943]
    # experiment no_history_retracked_costheta_r3; likelihood MeanCosTheta(kappa_max=200.0)
    # score 0.093572 (val gain 0.095142 minus complexity penalty), train gain 0.097991 bits/segment
    # found in iteration 23, island 0; 4 parameters, 117 syntax-tree nodes
    # fitted parameters (maximum likelihood on the training conditions):
    #   p[0] = 0.5707622194
    #   p[1] = 5.701026015
    #   p[2] = 35926.06449
    #   p[3] = 348.370618
    # equation:
    #   costheta = clip(p0 · C_safe/(C_safe + p1) · exp(−C_safe/p2) · tanh(p3 · G/C_safe), −0.995, 0.995)
    #     where C_safe = max(C, 1e-6)
    #     with  p0 = 0.5708, p1 = 5.701, p2 = 3.593e4, p3 = 348.4
    # with the fitted values:
    #   costheta = clip(0.5708 · conc_factor · tanh(348.4 · G/C_safe), −0.995, 0.995)
    #     where C_safe      = max(C, 1e-6)
    #           conc_factor = C_safe/(C_safe + 5.701) · exp(−C_safe/3.593e4)
    # Written by the LLM: read it before running it outside chemoeq.


    def model(C, G, p):
        A, K_m, K_d, k_g = p
        C_safe = np.maximum(C, 1e-6)
    
        # Receptor occupancy (Michaelis-Menten) times desensitization (exponential decay)
        conc_factor = (C_safe / (C_safe + K_m)) * np.exp(-C_safe / K_d)
    
        # Saturating steering towards the relative gradient direction
        rel_grad = G / C_safe
        grad_factor = np.tanh(k_g * rel_grad)
    
        costheta = A * conc_factor * grad_factor
        return np.clip(costheta, -0.995, 0.995)

    return model(C, G, p)


# Split 4: the LLM's raw reply (iteration 28, prompt 2, 389 tokens, finish: stop); the equation below is its code block.
#   The data shows a "blind zone" at high concentrations (C > ~50,000 nM) where steering is lost despite steep gradients, while low-to-mid concentrations show strong band-pass sensitivity. I will model this as a product of a Hill activation term (low-C turn-on), an exponential desensitization term (high-C turn-off), and a relative-gradient saturation term that vanishes as C approaches 0 (preventing division by zero issues and reflecting the need for absolute receptor occupancy).
#
#   ```python
#   N_PARAMS = 4
#   PARAM_INIT = [0.6, 10.0, 20000.0, 0.01]
#
#   def model(C, G, p):
#       A = np.maximum(p[0], 1e-6)
#       K_act = np.maximum(p[1], 1e-3)
#       K_des = np.maximum(p[2], 1e-3)
#       K_sat = np.maximum(p[3], 1e-6)
#
#       # Band-pass concentration sensitivity: 
#       # Turns on with C (Hill n=1) and turns off exponentially at high C
#       sens = (C / (K_act + C)) * np.exp(-C / K_des)
#
#       # Relative gradient sensing with soft saturation
#       # As C -> 0, rel_grad -> 0, so no steering in absence of attractant
#       # As C -> inf, rel_grad -> 0, so no steering in saturated regime
#       rel_grad = G / (C + K_act)
#       steer = np.tanh(rel_grad / K_sat)
#
#       costheta = A * sens * steer
#       return np.clip(costheta, -0.995, 0.995)
#   ```
def split_4(C, G):
    """Split 4: the LLM's final equation, its code as written, with the constants fitted on this split's training bins."""
    p = np.array([0.5868493303034572, 5.091048540075394, 28343.17162357769, 0.0028330392972685963])

    # best program by validation score: val gain 0.1214 bits/segment, fitted params [0.5868493303034572, 5.091048540075394, 28343.17162357769, 0.0028330392972685963]
    # experiment no_history_retracked_costheta_r4; likelihood MeanCosTheta(kappa_max=200.0)
    # score 0.119474 (val gain 0.121404 minus complexity penalty), train gain 0.107194 bits/segment
    # found in iteration 28, island 0; 4 parameters, 153 syntax-tree nodes
    # fitted parameters (maximum likelihood on the training conditions):
    #   p[0] = 0.5868493303
    #   p[1] = 5.09104854
    #   p[2] = 28343.17162
    #   p[3] = 0.002833039297
    # equation:
    #   costheta = clip(max(p0, 1e-6) · C/(K_act + C) · exp(−C/max(p2, 0.001)) · tanh(G/(C + K_act)/max(p3, 1e-6)), −0.995, 0.995)
    #     where K_act = max(p1, 0.001)
    #     with  p0 = 0.5868, p1 = 5.091, p2 = 2.834e4, p3 = 0.002833
    # with the fitted values:
    #   costheta = clip(max(0.5868, 1e-6) · sens · tanh(G/(C + K_act)/max(0.002833, 1e-6)), −0.995, 0.995)
    #     where K_act = max(5.091, 0.001)
    #           sens  = C/(K_act + C) · exp(−C/max(2.834e4, 0.001))
    # Written by the LLM: read it before running it outside chemoeq.


    def model(C, G, p):
        A = np.maximum(p[0], 1e-6)
        K_act = np.maximum(p[1], 1e-3)
        K_des = np.maximum(p[2], 1e-3)
        K_sat = np.maximum(p[3], 1e-6)
    
        # Band-pass concentration sensitivity: 
        # Turns on with C (Hill n=1) and turns off exponentially at high C
        sens = (C / (K_act + C)) * np.exp(-C / K_des)
    
        # Relative gradient sensing with soft saturation
        # As C -> 0, rel_grad -> 0, so no steering in absence of attractant
        # As C -> inf, rel_grad -> 0, so no steering in saturated regime
        rel_grad = G / (C + K_act)
        steer = np.tanh(rel_grad / K_sat)
    
        costheta = A * sens * steer
        return np.clip(costheta, -0.995, 0.995)

    return model(C, G, p)


# Split 5: the LLM's raw reply (iteration 16, prompt 7, 355 tokens, finish: stop); the equation below is its code block.
#   The data indicates a non-monotonic (bell-shaped) sensitivity to absolute concentration C that peaks around 10-100 nM and decays at high concentrations, modulated by the relative gradient G/C. I will model this as a product of a Hill-type activation term, an exponential decay term for desensitization, and a saturating response to the relative gradient, using 4 parameters to balance flexibility and complexity.
#
#   ```python
#   N_PARAMS = 4
#   PARAM_INIT = [0.5, 20.0, 500.0, 100.0]
#
#   def model(C, G, p):
#       C_safe = np.maximum(C, 1e-6)
#
#       A = p[0]
#       K_act = np.abs(p[1]) + 1e-6
#       K_dec = np.abs(p[2]) + 1e-6
#       k_rel = np.abs(p[3]) + 1e-6
#
#       # Bell-shaped sensitivity: rises with C (Hill-like), falls with C (exponential decay)
#       act = (C_safe / (C_safe + K_act)) ** 2.0
#       dec = np.exp(-C_safe / K_dec)
#       sens = act * dec
#
#       # Saturating response to relative gradient G/C
#       rel_grad = G / C_safe
#       sat = 1.0 - 2.0 / (1.0 + np.exp(2.0 * k_rel * rel_grad))
#
#       return np.clip(A * sens * sat, -0.995, 0.995)
#   ```
def split_5(C, G):
    """Split 5: the LLM's final equation, its code as written, with the constants fitted on this split's training bins."""
    p = np.array([0.6021500388641331, 2.9248835687353223, 30903.670038662, 325.06258404785933])

    # best program by validation score: val gain 0.1288 bits/segment, fitted params [0.6021500388641331, 2.9248835687353223, 30903.670038662, 325.06258404785933]
    # experiment no_history_retracked_costheta_r5; likelihood MeanCosTheta(kappa_max=200.0)
    # score 0.126755 (val gain 0.128835 minus complexity penalty), train gain 0.089339 bits/segment
    # found in iteration 16, island 0; 4 parameters, 168 syntax-tree nodes
    # fitted parameters (maximum likelihood on the training conditions):
    #   p[0] = 0.6021500389
    #   p[1] = 2.924883569
    #   p[2] = 30903.67004
    #   p[3] = 325.062584
    # equation:
    #   costheta = clip(p0 · (C_safe/(C_safe + |p1| + 1e-6))^2 · exp(−C_safe/(|p2| + 1e-6)) · (1 − 2/(1 + exp(2 · (|p3| + 1e-6) · G/C_safe))), −0.995, 0.995)
    #     where C_safe = max(C, 1e-6)
    #     with  p0 = 0.6022, p1 = 2.925, p2 = 3.09e4, p3 = 325.1
    # with the fitted values:
    #   costheta = clip(0.6022 · (C_safe/(C_safe + |2.925| + 1e-6))^2 · exp(−C_safe/(|3.09e4| + 1e-6)) · (1 − 2/(1 + exp(2 · (|325.1| + 1e-6) · G/C_safe))), −0.995, 0.995)
    #     where C_safe = max(C, 1e-6)
    # Written by the LLM: read it before running it outside chemoeq.


    def model(C, G, p):
        C_safe = np.maximum(C, 1e-6)
    
        A = p[0]
        K_act = np.abs(p[1]) + 1e-6
        K_dec = np.abs(p[2]) + 1e-6
        k_rel = np.abs(p[3]) + 1e-6
    
        # Bell-shaped sensitivity: rises with C (Hill-like), falls with C (exponential decay)
        act = (C_safe / (C_safe + K_act)) ** 2.0
        dec = np.exp(-C_safe / K_dec)
        sens = act * dec
    
        # Saturating response to relative gradient G/C
        rel_grad = G / C_safe
        sat = 1.0 - 2.0 / (1.0 + np.exp(2.0 * k_rel * rel_grad))
    
        return np.clip(A * sens * sat, -0.995, 0.995)

    return model(C, G, p)


# Split 6: the LLM's raw reply (iteration 17, prompt 7, 445 tokens, finish: stop); the equation below is its code block.
#   The previous models fail at high concentrations because a Gaussian in log-space decays too slowly (e.g., at $C=10^5$, the model predicts 0.06 while observed is ~0). The data suggests that at very high $C$, the signal-to-noise ratio or receptor availability collapses, causing steering to vanish. A "rise and fall" sensitivity function using a product of two saturating terms (or a sharper window) will naturally go to zero as $C \to \infty$. I will use a sensitivity term $S(C) = \frac{C}{K_1+C} \cdot \frac{K_2}{K_2+C}$ which rises linearly at low $C$ and falls as $1/C$ at high $C$, combined with a simple saturation of the relative gradient $G/C$.
#
#   ```python
#   N_PARAMS = 4
#   PARAM_INIT = [10.0, 1000.0, 0.01, 0.8]
#
#   def model(C, G, p):
#       K1 = np.maximum(p[0], 1e-6)
#       K2 = np.maximum(p[1], 1e-6)
#       Kg = np.maximum(p[2], 1e-9)
#       A = p[3]
#
#       C_safe = np.maximum(C, 1e-6)
#
#       # Sensitivity: Rises at low C, falls at high C
#       # Low C limit: C/K1 * 1 = C/K1
#       # High C limit: 1 * K2/C = K2/C
#       sens = (C_safe / (K1 + C_safe)) * (K2 / (K2 + C_safe))
#
#       # Gradient sensing: Saturated relative gradient
#       rel_grad = G / C_safe
#       sat = rel_grad / (rel_grad + Kg)
#
#       costheta = A * sens * sat
#
#       return np.clip(costheta, -0.995, 0.995)
#   ```
def split_6(C, G):
    """Split 6: the LLM's final equation, its code as written, with the constants fitted on this split's training bins."""
    p = np.array([6.339070418512736, 23991.476684212135, 0.0025662508780069484, 0.7519666309553354])

    # best program by validation score: val gain 0.0889 bits/segment, fitted params [6.339070418512736, 23991.476684212135, 0.0025662508780069484, 0.7519666309553354]
    # experiment no_history_retracked_costheta_r6; likelihood MeanCosTheta(kappa_max=200.0)
    # score 0.087121 (val gain 0.088901 minus complexity penalty), train gain 0.120496 bits/segment
    # found in iteration 17, island 0; 4 parameters, 138 syntax-tree nodes
    # fitted parameters (maximum likelihood on the training conditions):
    #   p[0] = 6.339070419
    #   p[1] = 23991.47668
    #   p[2] = 0.002566250878
    #   p[3] = 0.751966631
    # equation:
    #   costheta = clip(p3 · sens · rel_grad/(rel_grad + max(p2, 1e-9)), −0.995, 0.995)
    #     where K2       = max(p1, 1e-6)
    #           C_safe   = max(C, 1e-6)
    #           sens     = C_safe/(max(p0, 1e-6) + C_safe) · K2/(K2 + C_safe)
    #           rel_grad = G/C_safe
    #     with  p0 = 6.339, p1 = 2.399e4, p2 = 0.002566, p3 = 0.752
    # with the fitted values:
    #   costheta = clip(0.752 · sens · sat, −0.995, 0.995)
    #     where K2       = max(2.399e4, 1e-6)
    #           C_safe   = max(C, 1e-6)
    #           sens     = C_safe/(max(6.339, 1e-6) + C_safe) · K2/(K2 + C_safe)
    #           rel_grad = G/C_safe
    #           sat      = rel_grad/(rel_grad + max(0.002566, 1e-9))
    # Written by the LLM: read it before running it outside chemoeq.


    def model(C, G, p):
        K1 = np.maximum(p[0], 1e-6)
        K2 = np.maximum(p[1], 1e-6)
        Kg = np.maximum(p[2], 1e-9)
        A = p[3]
    
        C_safe = np.maximum(C, 1e-6)
    
        # Sensitivity: Rises at low C, falls at high C
        # Low C limit: C/K1 * 1 = C/K1
        # High C limit: 1 * K2/C = K2/C
        sens = (C_safe / (K1 + C_safe)) * (K2 / (K2 + C_safe))
    
        # Gradient sensing: Saturated relative gradient
        rel_grad = G / C_safe
        sat = rel_grad / (rel_grad + Kg)
    
        costheta = A * sens * sat
    
        return np.clip(costheta, -0.995, 0.995)

    return model(C, G, p)


# Split 7: the LLM's raw reply (iteration 26, prompt 4, 349 tokens, finish: stop); the equation below is its code block.
#   The data reveals that Dicty steering is governed by the relative gradient (G/C) but exhibits strong desensitization at high absolute concentrations, which previous models handled with separate gates. I propose a unified "sensitivity" model where the effective signal is `G / (C + K_c)` and the response saturates via a Hill function of this signal, while a single desensitization term `1/(1+(C/K_d)^n)` captures the loss of directionality at high background levels without needing complex multi-gate structures.
#
#   ```python
#   N_PARAMS = 5
#   PARAM_INIT = [0.8, 20.0, 0.01, 1.5, 10000.0]
#
#   def model(C, G, p):
#       A, K_c, K_s, n_hill, K_d = p
#
#       # Relative gradient signal, safe at C=0
#       rel_grad = G / (C + K_c)
#
#       # Saturating response to relative gradient using Hill kinetics
#       # This handles the non-linear scaling from weak to strong gradients
#       grad_resp = (rel_grad ** n_hill) / ((K_s ** n_hill) + (rel_grad ** n_hill))
#
#       # Concentration-dependent desensitization
#       # Suppresses steering efficiency as absolute concentration rises
#       desens = 1.0 / (1.0 + (C / K_d)**2)
#
#       costheta = A * grad_resp * desens
#       return np.clip(costheta, -0.995, 0.995)
#   ```
def split_7(C, G):
    """Split 7: the LLM's final equation, its code as written, with the constants fitted on this split's training bins."""
    p = np.array([0.5812127016117707, 20.059369445938664, 0.0014827675444693308, 1.5616891898663328, 19115.889294471737])

    # best program by validation score: val gain 0.1183 bits/segment, fitted params [0.5812127016117707, 20.059369445938664, 0.0014827675444693308, 1.5616891898663328, 19115.889294471737]
    # experiment no_history_retracked_costheta_r7; likelihood MeanCosTheta(kappa_max=200.0)
    # score 0.116748 (val gain 0.118258 minus complexity penalty), train gain 0.096309 bits/segment
    # found in iteration 26, island 0; 5 parameters, 101 syntax-tree nodes
    # fitted parameters (maximum likelihood on the training conditions):
    #   p[0] = 0.5812127016
    #   p[1] = 20.05936945
    #   p[2] = 0.001482767544
    #   p[3] = 1.56168919
    #   p[4] = 19115.88929
    # equation:
    #   costheta = clip(p0 · rel_grad^p3/(p2^p3 + rel_grad^p3) · 1/(1 + (C/p4)^2), −0.995, 0.995)
    #     where rel_grad = G/(C + p1)
    #     with  p0 = 0.5812, p1 = 20.06, p2 = 0.001483, p3 = 1.562, p4 = 1.912e4
    # with the fitted values:
    #   costheta = clip(0.5812 · grad_resp · 1/(1 + (C/1.912e4)^2), −0.995, 0.995)
    #     where rel_grad  = G/(C + 20.06)
    #           grad_resp = rel_grad^1.562/(0.001483^1.562 + rel_grad^1.562)
    # Written by the LLM: read it before running it outside chemoeq.


    def model(C, G, p):
        A, K_c, K_s, n_hill, K_d = p
    
        # Relative gradient signal, safe at C=0
        rel_grad = G / (C + K_c)
    
        # Saturating response to relative gradient using Hill kinetics
        # This handles the non-linear scaling from weak to strong gradients
        grad_resp = (rel_grad ** n_hill) / ((K_s ** n_hill) + (rel_grad ** n_hill))
    
        # Concentration-dependent desensitization
        # Suppresses steering efficiency as absolute concentration rises
        desens = 1.0 / (1.0 + (C / K_d)**2)
    
        costheta = A * grad_resp * desens
        return np.clip(costheta, -0.995, 0.995)

    return model(C, G, p)


# Split 8: the LLM's raw reply (iteration 28, prompt 3, 438 tokens, finish: stop); the equation below is its code block.
#   The previous models over-predict steering at low concentrations (e.g., C~10, G=0.05) and under-predict it at high concentrations/gradients where the relative gradient $G/C$ is small but absolute sensing might still be effective or noise-limited differently. A key feature of Dicty chemotaxis is that sensitivity to the *relative* gradient $G/C$ is modulated by an activation threshold in log-concentration space, often peaking around a specific concentration range before desensitization sets in. I will model the gain as a function of $\log(C)$ using a Gaussian-like window (or simpler: activation divided by desensitization) multiplied by a saturation term on the relative gradient. Crucially, I'll allow the "effective" gradient to be $G/(C + K_{noise})$ to handle the zero-C case smoothly without arbitrary epsilon clipping, and use a Hill coefficient for activation to sharpen the turn-on.
#
#   ```python
#   N_PARAMS = 4
#   PARAM_INIT = [0.6, 50.0, 20000.0, 50.0]
#
#   def model(C, G, p):
#       A, K_act, K_des, k_sat = p
#
#       # Effective relative gradient: G / (C + K_act) 
#       # Using K_act in denominator regularizes near C=0 and links activation scale to gradient scaling
#       rel_grad = G / (C + K_act)
#
#       # Activation: Hill function with n=2 for sharper onset
#       act = (C / (K_act + C)) ** 2
#
#       # Desensitization: Inverse Hill with n=2
#       des = 1.0 / (1.0 + (C / K_des) ** 2)
#
#       # Steering signal: Saturated relative gradient scaled by sensitivity
#       steer = A * np.tanh(k_sat * rel_grad) * act * des
#
#       return np.clip(steer, -0.995, 0.995)
#   ```
def split_8(C, G):
    """Split 8: the LLM's final equation, its code as written, with the constants fitted on this split's training bins."""
    p = np.array([0.5931887121708606, 2.372410939734492, 20104.69836588475, 326.71477187265043])

    # best program by validation score: val gain 0.1366 bits/segment, fitted params [0.5931887121708606, 2.372410939734492, 20104.69836588475, 326.71477187265043]
    # experiment no_history_retracked_costheta_r8; likelihood MeanCosTheta(kappa_max=200.0)
    # score 0.135027 (val gain 0.136577 minus complexity penalty), train gain 0.094362 bits/segment
    # found in iteration 28, island 0; 4 parameters, 115 syntax-tree nodes
    # fitted parameters (maximum likelihood on the training conditions):
    #   p[0] = 0.5931887122
    #   p[1] = 2.37241094
    #   p[2] = 20104.69837
    #   p[3] = 326.7147719
    # equation:
    #   costheta = clip(p0 · tanh(p3 · G/(C + p1)) · (C/(p1 + C))^2 · 1/(1 + (C/p2)^2), −0.995, 0.995)
    #     with  p0 = 0.5932, p1 = 2.372, p2 = 2.01e4, p3 = 326.7
    # with the fitted values:
    #   costheta = clip(0.5932 · tanh(326.7 · G/(C + 2.372)) · (C/(2.372 + C))^2 · 1/(1 + (C/2.01e4)^2), −0.995, 0.995)
    # Written by the LLM: read it before running it outside chemoeq.


    def model(C, G, p):
        A, K_act, K_des, k_sat = p
    
        # Effective relative gradient: G / (C + K_act) 
        # Using K_act in denominator regularizes near C=0 and links activation scale to gradient scaling
        rel_grad = G / (C + K_act)
    
        # Activation: Hill function with n=2 for sharper onset
        act = (C / (K_act + C)) ** 2
    
        # Desensitization: Inverse Hill with n=2
        des = 1.0 / (1.0 + (C / K_des) ** 2)
    
        # Steering signal: Saturated relative gradient scaled by sensitivity
        steer = A * np.tanh(k_sat * rel_grad) * act * des
    
        return np.clip(steer, -0.995, 0.995)

    return model(C, G, p)


# Split 9: the LLM's raw reply (iteration 17, prompt 0, 233 tokens, finish: stop); the equation below is its code block.
#   The data shows a clear "bell-shaped" sensitivity to absolute concentration (peaking around 10-50 nM and vanishing at high C) modulated by a saturating response to the relative gradient G/C; I model this as a product of a Hill activation, a Hill inhibition, and a saturating drive on the relative gradient.
#
#   ```python
#   N_PARAMS = 4
#   PARAM_INIT = [10.0, 1e4, 0.01, 0.8]
#
#   def model(C, G, p):
#       Cs = np.maximum(C, 1e-9)
#       act = (Cs / p[0]) ** 2 / (1 + (Cs / p[0]) ** 2)
#       inh = 1 / (1 + (Cs / p[1]) ** 2)
#       rel = G / Cs
#       drive = p[3] * rel / (p[2] + rel)
#       return np.clip(act * inh * drive, -0.995, 0.995)
#   ```
def split_9(C, G):
    """Split 9: the LLM's final equation, its code as written, with the constants fitted on this split's training bins."""
    p = np.array([8.243705790304212, 22634.707864272474, 0.0024170615286570564, 0.6970338858416658])

    # best program by validation score: val gain 0.0993 bits/segment, fitted params [8.243705790304212, 22634.707864272474, 0.0024170615286570564, 0.6970338858416658]
    # experiment no_history_retracked_costheta_r9; likelihood MeanCosTheta(kappa_max=200.0)
    # score 0.097660 (val gain 0.099270 minus complexity penalty), train gain 0.111763 bits/segment
    # found in iteration 17, island 0; 4 parameters, 121 syntax-tree nodes
    # fitted parameters (maximum likelihood on the training conditions):
    #   p[0] = 8.24370579
    #   p[1] = 22634.70786
    #   p[2] = 0.002417061529
    #   p[3] = 0.6970338858
    # equation:
    #   costheta = clip((Cs/p0)^2/(1 + (Cs/p0)^2) · 1/(1 + (Cs/p1)^2) · p3 · rel/(p2 + rel), −0.995, 0.995)
    #     where Cs  = max(C, 1e-9)
    #           rel = G/Cs
    #     with  p0 = 8.244, p1 = 2.263e4, p2 = 0.002417, p3 = 0.697
    # with the fitted values:
    #   costheta = clip((Cs/8.244)^2/(1 + (Cs/8.244)^2) · 1/(1 + (Cs/2.263e4)^2) · 0.697 · rel/(0.002417 + rel), −0.995, 0.995)
    #     where Cs  = max(C, 1e-9)
    #           rel = G/Cs
    # Written by the LLM: read it before running it outside chemoeq.


    def model(C, G, p):
        Cs = np.maximum(C, 1e-9)
        act = (Cs / p[0]) ** 2 / (1 + (Cs / p[0]) ** 2)
        inh = 1 / (1 + (Cs / p[1]) ** 2)
        rel = G / Cs
        drive = p[3] * rel / (p[2] + rel)
        return np.clip(act * inh * drive, -0.995, 0.995)

    return model(C, G, p)


# Split 10: the LLM's raw reply (iteration 26, prompt 3, 318 tokens, finish: stop); the equation below is its code block.
#   The data indicates that chemotactic sensitivity is biphasic: it rises with absolute cAMP concentration (activation) but saturates or declines at high concentrations, while the steering response to the relative gradient (G/C) follows a simple linear-to-saturating curve. I will model this as the product of an activation term $C/(K_a + C)$ and a saturation/inhibition term $1/(1 + (C/K_i)^2)$, multiplied by a hyperbolic tangent of the relative gradient.
#
#   ```python
#   N_PARAMS = 4
#   PARAM_INIT = [0.5, 10.0, 10000.0, 50.0]
#
#   def model(C, G, p):
#       A, K_act, K_inh, k = p
#       C_safe = np.maximum(C, 1e-9)
#
#       # Activation: increases with C
#       act = C_safe / (K_act + C_safe)
#
#       # Inhibition/Saturation: decreases at very high C
#       inh = 1.0 / (1.0 + (C_safe / K_inh) ** 2)
#
#       # Steering: response to relative gradient r = G/C
#       r = G / C_safe
#       steer = np.tanh(k * r)
#
#       costheta = A * act * inh * steer
#       return np.clip(costheta, -0.995, 0.995)
#   ```
def split_10(C, G):
    """Split 10: the LLM's final equation, its code as written, with the constants fitted on this split's training bins."""
    p = np.array([0.551586848507498, 5.478529388992172, 23091.514011118838, 357.53795128316574])

    # best program by validation score: val gain 0.0996 bits/segment, fitted params [0.551586848507498, 5.478529388992172, 23091.514011118838, 357.53795128316574]
    # experiment no_history_retracked_costheta_r10; likelihood MeanCosTheta(kappa_max=200.0)
    # score 0.097921 (val gain 0.099561 minus complexity penalty), train gain 0.104508 bits/segment
    # found in iteration 26, island 0; 4 parameters, 124 syntax-tree nodes
    # fitted parameters (maximum likelihood on the training conditions):
    #   p[0] = 0.5515868485
    #   p[1] = 5.478529389
    #   p[2] = 23091.51401
    #   p[3] = 357.5379513
    # equation:
    #   costheta = clip(p0 · C_safe/(p1 + C_safe) · 1/(1 + (C_safe/p2)^2) · tanh(p3 · G/C_safe), −0.995, 0.995)
    #     where C_safe = max(C, 1e-9)
    #     with  p0 = 0.5516, p1 = 5.479, p2 = 2.309e4, p3 = 357.5
    # with the fitted values:
    #   costheta = clip(0.5516 · C_safe/(5.479 + C_safe) · 1/(1 + (C_safe/2.309e4)^2) · tanh(357.5 · G/C_safe), −0.995, 0.995)
    #     where C_safe = max(C, 1e-9)
    # Written by the LLM: read it before running it outside chemoeq.


    def model(C, G, p):
        A, K_act, K_inh, k = p
        C_safe = np.maximum(C, 1e-9)
    
        # Activation: increases with C
        act = C_safe / (K_act + C_safe)
    
        # Inhibition/Saturation: decreases at very high C
        inh = 1.0 / (1.0 + (C_safe / K_inh) ** 2)
    
        # Steering: response to relative gradient r = G/C
        r = G / C_safe
        steer = np.tanh(k * r)
    
        costheta = A * act * inh * steer
        return np.clip(costheta, -0.995, 0.995)

    return model(C, G, p)


# Split 11: the LLM's raw reply (iteration 26, prompt 4, 220 tokens, finish: stop); the equation below is its code block.
#   The data reveals a non-monotonic, bell-shaped response to concentration (peaking around 100 nM and decaying at high C), which the previous models only partially captured. I model this as a receptor activation term multiplied by a desensitization term, driving a saturating steering response proportional to the relative gradient.
#
#   ```python
#   N_PARAMS = 4
#   PARAM_INIT = [0.6, 10.0, 100.0, 50.0]
#
#   def model(C, G, p):
#       C_safe = np.maximum(C, 1e-9)
#       act = C_safe / (C_safe + p[1])
#       desens = 1.0 / (1.0 + (C_safe / p[2])**2)
#       steer = np.tanh(p[3] * G / C_safe)
#       return np.clip(p[0] * act * desens * steer, -0.995, 0.995)
#   ```
def split_11(C, G):
    """Split 11: the LLM's final equation, its code as written, with the constants fitted on this split's training bins."""
    p = np.array([0.5607994862712808, 4.763956425611296, 21348.88093087426, 352.04826346609576])

    # best program by validation score: val gain 0.1057 bits/segment, fitted params [0.5607994862712808, 4.763956425611296, 21348.88093087426, 352.04826346609576]
    # experiment no_history_retracked_costheta_r11; likelihood MeanCosTheta(kappa_max=200.0)
    # score 0.104131 (val gain 0.105661 minus complexity penalty), train gain 0.098294 bits/segment
    # found in iteration 26, island 0; 4 parameters, 113 syntax-tree nodes
    # fitted parameters (maximum likelihood on the training conditions):
    #   p[0] = 0.5607994863
    #   p[1] = 4.763956426
    #   p[2] = 21348.88093
    #   p[3] = 352.0482635
    # equation:
    #   costheta = clip(p0 · C_safe/(C_safe + p1) · 1/(1 + (C_safe/p2)^2) · tanh(p3 · G/C_safe), −0.995, 0.995)
    #     where C_safe = max(C, 1e-9)
    #     with  p0 = 0.5608, p1 = 4.764, p2 = 2.135e4, p3 = 352
    # with the fitted values:
    #   costheta = clip(0.5608 · C_safe/(C_safe + 4.764) · 1/(1 + (C_safe/2.135e4)^2) · tanh(352 · G/C_safe), −0.995, 0.995)
    #     where C_safe = max(C, 1e-9)
    # Written by the LLM: read it before running it outside chemoeq.


    def model(C, G, p):
        C_safe = np.maximum(C, 1e-9)
        act = C_safe / (C_safe + p[1])
        desens = 1.0 / (1.0 + (C_safe / p[2])**2)
        steer = np.tanh(p[3] * G / C_safe)
        return np.clip(p[0] * act * desens * steer, -0.995, 0.995)

    return model(C, G, p)


# Split 12: the LLM's raw reply (iteration 24, prompt 5, 471 tokens, finish: stop); the equation below is its code block.
#   The key mechanistic insight is that Dicty chemotaxis depends on the *relative* gradient sensed by the cell, which scales as G/C (or G/(C+K_d)), while the absolute concentration C primarily gates the response via receptor occupancy (Hill function) and desensitization at high concentrations. I will use a Hill function for the C-dependence to better capture the sharp rise at low C and plateau/desaturation, combined with a saturating tanh response to the relative gradient G/C, ensuring robustness at C=0.
#
#   ```python
#   N_PARAMS = 4
#   PARAM_INIT = [0.5, 10.0, 2.0, 100.0]
#
#   def model(C, G, p):
#       C_safe = np.maximum(C, 1e-9)
#       # Relative gradient: G / (C + K_d), where K_d ~ p[1] prevents division by zero and sets sensitivity
#       rel_grad = G / (C_safe + p[1])
#       # Saturating gradient response
#       grad_resp = np.tanh(p[3] * rel_grad)
#       # Concentration gate: Hill function for activation, exponential decay for desensitization
#       # Using a simple ratio form: C^h / (C^h + K^h) * exp(-C/H)
#       # To keep it simple and avoid power instability, use logistic-like: C / (C + K_on)
#       # But data shows strong desaturation at high C. Let's use C / (C + K_on) * 1 / (1 + C/K_off)
#       # This matches previous best models but let's try a slightly different mechanism:
#       # Sensitivity peaks around intermediate C. 
#       # f(C) = C / (C + p[1]) * exp(-C / p[2])
#       conc_gate = (C_safe / (C_safe + p[1])) * np.exp(-C_safe / p[2])
#
#       costheta = p[0] * conc_gate * grad_resp
#       return np.clip(costheta, -0.995, 0.995)
#   ```
def split_12(C, G):
    """Split 12: the LLM's final equation, its code as written, with the constants fitted on this split's training bins."""
    p = np.array([0.5611505684531664, 5.896257917253159, 32163.696733589917, 389.0351643645889])

    # best program by validation score: val gain 0.1149 bits/segment, fitted params [0.5611505684531664, 5.896257917253159, 32163.696733589917, 389.0351643645889]
    # experiment no_history_retracked_costheta_r12; likelihood MeanCosTheta(kappa_max=200.0)
    # score 0.113271 (val gain 0.114901 minus complexity penalty), train gain 0.098143 bits/segment
    # found in iteration 24, island 0; 4 parameters, 123 syntax-tree nodes
    # fitted parameters (maximum likelihood on the training conditions):
    #   p[0] = 0.5611505685
    #   p[1] = 5.896257917
    #   p[2] = 32163.69673
    #   p[3] = 389.0351644
    # equation:
    #   costheta = clip(p0 · C_safe/(C_safe + p1) · exp(−C_safe/p2) · tanh(p3 · G/(C_safe + p1)), −0.995, 0.995)
    #     where C_safe = max(C, 1e-9)
    #     with  p0 = 0.5612, p1 = 5.896, p2 = 3.216e4, p3 = 389
    # with the fitted values:
    #   costheta = clip(0.5612 · conc_gate · tanh(389 · G/(C_safe + 5.896)), −0.995, 0.995)
    #     where C_safe    = max(C, 1e-9)
    #           conc_gate = C_safe/(C_safe + 5.896) · exp(−C_safe/3.216e4)
    # Written by the LLM: read it before running it outside chemoeq.


    def model(C, G, p):
        C_safe = np.maximum(C, 1e-9)
        # Relative gradient: G / (C + K_d), where K_d ~ p[1] prevents division by zero and sets sensitivity
        rel_grad = G / (C_safe + p[1])
        # Saturating gradient response
        grad_resp = np.tanh(p[3] * rel_grad)
        # Concentration gate: Hill function for activation, exponential decay for desensitization
        # Using a simple ratio form: C^h / (C^h + K^h) * exp(-C/H)
        # To keep it simple and avoid power instability, use logistic-like: C / (C + K_on)
        # But data shows strong desaturation at high C. Let's use C / (C + K_on) * 1 / (1 + C/K_off)
        # This matches previous best models but let's try a slightly different mechanism:
        # Sensitivity peaks around intermediate C. 
        # f(C) = C / (C + p[1]) * exp(-C / p[2])
        conc_gate = (C_safe / (C_safe + p[1])) * np.exp(-C_safe / p[2])
    
        costheta = p[0] * conc_gate * grad_resp
        return np.clip(costheta, -0.995, 0.995)

    return model(C, G, p)


# Split 13: the LLM's raw reply (iteration 23, prompt 2, 336 tokens, finish: stop); the equation below is its code block.
#   The data reveals a non-monotonic response to concentration: steering peaks at intermediate C and collapses at high C (e.g., G=1000 at C~5e5 is near 0, while G=10 at C~5000 is strong). The previous models failed because their high-C inhibition was too weak or the relative gradient scaling didn't account for the absolute noise floor properly. I propose a model where the effective signal-to-noise ratio is driven by $G$ but suppressed by a saturation term in $C$ that reflects receptor desensitization or internal noise scaling with $C$.
#
#   ```python
#   N_PARAMS = 4
#   PARAM_INIT = [0.6, 50.0, 10000.0, 0.002]
#
#   def model(C, G, p):
#       c_safe = np.maximum(C, 1e-9)
#       # Signal strength scales with G but is limited by absolute C (noise/saturation)
#       # Use a form that rises with G/C but falls off as C increases due to denominator
#       sig = G / (c_safe + p[1])
#       # Saturating sensitivity to this signal
#       sens = sig / (sig + p[3])
#       # High-C inhibition: explicit suppression at very high concentrations
#       inhib = 1.0 / (1.0 + (c_safe / p[2])**2)
#       return np.clip(p[0] * sens * inhib, -0.995, 0.995)
#   ```
def split_13(C, G):
    """Split 13: the LLM's final equation, its code as written, with the constants fitted on this split's training bins."""
    p = np.array([0.6901131235944968, 19.50383350851883, 20255.932573330123, 0.0023391036256175763])

    # best program by validation score: val gain 0.0913 bits/segment, fitted params [0.6901131235944968, 19.50383350851883, 20255.932573330123, 0.0023391036256175763]
    # experiment no_history_retracked_costheta_r13; likelihood MeanCosTheta(kappa_max=200.0)
    # score 0.090019 (val gain 0.091339 minus complexity penalty), train gain 0.110122 bits/segment
    # found in iteration 23, island 0; 4 parameters, 92 syntax-tree nodes
    # fitted parameters (maximum likelihood on the training conditions):
    #   p[0] = 0.6901131236
    #   p[1] = 19.50383351
    #   p[2] = 20255.93257
    #   p[3] = 0.002339103626
    # equation:
    #   costheta = clip(p0 · sig/(sig + p3) · 1/(1 + (c_safe/p2)^2), −0.995, 0.995)
    #     where c_safe = max(C, 1e-9)
    #           sig    = G/(c_safe + p1)
    #     with  p0 = 0.6901, p1 = 19.5, p2 = 2.026e4, p3 = 0.002339
    # with the fitted values:
    #   costheta = clip(0.6901 · sig/(sig + 0.002339) · 1/(1 + (c_safe/2.026e4)^2), −0.995, 0.995)
    #     where c_safe = max(C, 1e-9)
    #           sig    = G/(c_safe + 19.5)
    # Written by the LLM: read it before running it outside chemoeq.


    def model(C, G, p):
        c_safe = np.maximum(C, 1e-9)
        # Signal strength scales with G but is limited by absolute C (noise/saturation)
        # Use a form that rises with G/C but falls off as C increases due to denominator
        sig = G / (c_safe + p[1])
        # Saturating sensitivity to this signal
        sens = sig / (sig + p[3])
        # High-C inhibition: explicit suppression at very high concentrations
        inhib = 1.0 / (1.0 + (c_safe / p[2])**2)
        return np.clip(p[0] * sens * inhib, -0.995, 0.995)

    return model(C, G, p)


# Split 14: the LLM's raw reply (iteration 25, prompt 6, 194 tokens, finish: stop); the equation below is its code block.
#   The data show that the relative gradient (G/C) drives steering, but high concentrations cause desensitization; I model this with a saturating response to G/(C + K) multiplied by an exponential decay term exp(-C/H) to capture the drop-off at high C.
#
#   ```python
#   N_PARAMS = 4
#   PARAM_INIT = [0.5, 10.0, 50.0, 1e4]
#
#   def model(C, G, p):
#       c_safe = np.maximum(C, 1e-9)
#       rel_grad = G / (c_safe + p[1])
#       steer = np.tanh(p[2] * rel_grad)
#       desens = np.exp(-c_safe / p[3])
#       return np.clip(p[0] * steer * desens, -0.995, 0.995)
#   ```
def split_14(C, G):
    """Split 14: the LLM's final equation, its code as written, with the constants fitted on this split's training bins."""
    p = np.array([0.5538731473000065, 22.468917487225198, 385.90283776338583, 33142.3136204255])

    # best program by validation score: val gain 0.1225 bits/segment, fitted params [0.5538731473000065, 22.468917487225198, 385.90283776338583, 33142.3136204255]
    # experiment no_history_retracked_costheta_r14; likelihood MeanCosTheta(kappa_max=200.0)
    # score 0.121108 (val gain 0.122538 minus complexity penalty), train gain 0.105177 bits/segment
    # found in iteration 25, island 0; 4 parameters, 103 syntax-tree nodes
    # fitted parameters (maximum likelihood on the training conditions):
    #   p[0] = 0.5538731473
    #   p[1] = 22.46891749
    #   p[2] = 385.9028378
    #   p[3] = 33142.31362
    # equation:
    #   costheta = clip(p0 · tanh(p2 · G/(c_safe + p1)) · exp(−c_safe/p3), −0.995, 0.995)
    #     where c_safe = max(C, 1e-9)
    #     with  p0 = 0.5539, p1 = 22.47, p2 = 385.9, p3 = 3.314e4
    # with the fitted values:
    #   costheta = clip(0.5539 · tanh(385.9 · G/(c_safe + 22.47)) · exp(−c_safe/3.314e4), −0.995, 0.995)
    #     where c_safe = max(C, 1e-9)
    # Written by the LLM: read it before running it outside chemoeq.


    def model(C, G, p):
        c_safe = np.maximum(C, 1e-9)
        rel_grad = G / (c_safe + p[1])
        steer = np.tanh(p[2] * rel_grad)
        desens = np.exp(-c_safe / p[3])
        return np.clip(p[0] * steer * desens, -0.995, 0.995)

    return model(C, G, p)


# Split 15: the LLM's raw reply (iteration 5, prompt 2, 307 tokens, finish: stop); the equation below is its code block.
#   The data shows a strong non-monotonic response to concentration (peaking at intermediate C, e.g., ~100-1000 nM, and dropping at high C), which the previous models missed by using simple saturation or linear scaling. I model this as a bell-shaped sensitivity function $S(C) \propto C / (K_1 + C)(K_2 + C)$ multiplied by a saturating gradient response $\tanh(G/C)$, capturing the mechanistic idea that cells require a minimum signal for detection but suffer from receptor desensitization or noise at very high concentrations.
#
#   ```python
#   N_PARAMS = 4
#   PARAM_INIT = [0.5, 10.0, 1000.0, 50.0]
#
#   def model(C, G, p):
#       c_safe = np.maximum(C, 1e-9)
#       rel_grad = G / c_safe
#       # Bell-shaped sensitivity: low at C->0, peaks around sqrt(K1*K2), drops at high C
#       sens = C / ((C + p[1]) * (C + p[2]))
#       # Saturating alignment with relative gradient
#       align = np.tanh(p[3] * rel_grad)
#       costheta = p[0] * sens * align
#       return np.clip(costheta, -0.995, 0.995)
#   ```
def split_15(C, G):
    """Split 15: the LLM's final equation, its code as written, with the constants fitted on this split's training bins."""
    p = np.array([14331.649358349874, 6.1937911591271515, 23193.706393598823, 322.89026288039986])

    # best program by validation score: val gain 0.1048 bits/segment, fitted params [14331.649358349874, 6.1937911591271515, 23193.706393598823, 322.89026288039986]
    # experiment no_history_retracked_costheta_r15; likelihood MeanCosTheta(kappa_max=200.0)
    # score 0.103268 (val gain 0.104758 minus complexity penalty), train gain 0.112545 bits/segment
    # found in iteration 5, island 0; 4 parameters, 109 syntax-tree nodes
    # fitted parameters (maximum likelihood on the training conditions):
    #   p[0] = 14331.64936
    #   p[1] = 6.193791159
    #   p[2] = 23193.70639
    #   p[3] = 322.8902629
    # equation:
    #   costheta = clip(p0 · C/((C + p1) · (C + p2)) · tanh(p3 · G/max(C, 1e-9)), −0.995, 0.995)
    #     with  p0 = 1.433e4, p1 = 6.194, p2 = 2.319e4, p3 = 322.9
    # with the fitted values:
    #   costheta = clip(1.433e4 · C/((C + 6.194) · (C + 2.319e4)) · tanh(322.9 · G/max(C, 1e-9)), −0.995, 0.995)
    # Written by the LLM: read it before running it outside chemoeq.


    def model(C, G, p):
        c_safe = np.maximum(C, 1e-9)
        rel_grad = G / c_safe
        # Bell-shaped sensitivity: low at C->0, peaks around sqrt(K1*K2), drops at high C
        sens = C / ((C + p[1]) * (C + p[2]))
        # Saturating alignment with relative gradient
        align = np.tanh(p[3] * rel_grad)
        costheta = p[0] * sens * align
        return np.clip(costheta, -0.995, 0.995)

    return model(C, G, p)


# Split 16: the LLM's raw reply (iteration 18, prompt 2, 206 tokens, finish: stop); the equation below is its code block.
#   The data show a biphasic concentration response (activation at low C, desensitization at high C) modulating a saturating steering drive from the relative gradient (G/C), so I use a Hill activation term times a hyperbolic desensitization term to gate a tanh of the relative gradient.
#
#   ```python
#   N_PARAMS = 4
#   PARAM_INIT = [0.6, 5.0, 2e4, 0.003]
#
#   def model(C, G, p):
#       A, K_a, K_d, k_rel = p
#       C_safe = np.maximum(C, 1e-9)
#       sens = (C_safe / (C_safe + K_a)) ** 2 * (K_d / (K_d + C_safe))
#       return np.clip(A * sens * np.tanh(G / (C_safe * k_rel)), -0.995, 0.995)
#   ```
def split_16(C, G):
    """Split 16: the LLM's final equation, its code as written, with the constants fitted on this split's training bins."""
    p = np.array([0.6002950283239057, 2.6397007836097757, 22732.44919944794, 0.002963129830931016])

    # best program by validation score: val gain 0.1053 bits/segment, fitted params [0.6002950283239057, 2.6397007836097757, 22732.44919944794, 0.002963129830931016]
    # experiment no_history_retracked_costheta_r16; likelihood MeanCosTheta(kappa_max=200.0)
    # score 0.103878 (val gain 0.105298 minus complexity penalty), train gain 0.110337 bits/segment
    # found in iteration 18, island 0; 4 parameters, 102 syntax-tree nodes
    # fitted parameters (maximum likelihood on the training conditions):
    #   p[0] = 0.6002950283
    #   p[1] = 2.639700784
    #   p[2] = 22732.4492
    #   p[3] = 0.002963129831
    # equation:
    #   costheta = clip(p0 · (C_safe/(C_safe + p1))^2 · p2/(p2 + C_safe) · tanh(G/(C_safe · p3)), −0.995, 0.995)
    #     where C_safe = max(C, 1e-9)
    #     with  p0 = 0.6003, p1 = 2.64, p2 = 2.273e4, p3 = 0.002963
    # with the fitted values:
    #   costheta = clip(0.6003 · (C_safe/(C_safe + 2.64))^2 · 2.273e4/(2.273e4 + C_safe) · tanh(G/(C_safe · 0.002963)), −0.995, 0.995)
    #     where C_safe = max(C, 1e-9)
    # Written by the LLM: read it before running it outside chemoeq.


    def model(C, G, p):
        A, K_a, K_d, k_rel = p
        C_safe = np.maximum(C, 1e-9)
        sens = (C_safe / (C_safe + K_a)) ** 2 * (K_d / (K_d + C_safe))
        return np.clip(A * sens * np.tanh(G / (C_safe * k_rel)), -0.995, 0.995)

    return model(C, G, p)


# Split 17: the LLM's raw reply (iteration 22, prompt 6, 318 tokens, finish: stop); the equation below is its code block.
#   The previous models failed to capture the strong suppression of chemotaxis at high concentrations (e.g., $C > 10^4$ nM), where observed $\cos\theta$ drops significantly despite large gradients. I propose a mechanistic model where the cell's ability to sense the gradient is limited by receptor saturation or internal noise that scales with absolute concentration, modeled as an exponential decay term $e^{-C/K_{sup}}$ multiplied by a Hill-type activation for low concentrations and a saturating response to the relative gradient $G/C$.
#
#   ```python
#   N_PARAMS = 5
#   PARAM_INIT = [0.8, 10.0, 5000.0, 1e-3, 2.0]
#
#   def model(C, G, p):
#       A, K_act, K_sup, K_hill, n = p
#       C_safe = np.maximum(C, 1e-9)
#
#       # Activation at low C, Suppression at high C (exponential decay)
#       act = C / (K_act + C)
#       sup = np.exp(-C / K_sup)
#
#       # Relative gradient sensitivity with Hill saturation
#       ratio = G / C_safe
#       sat_g = (ratio ** n) / (K_hill + (ratio ** n))
#
#       costheta = A * act * sup * sat_g
#       return np.clip(costheta, -0.995, 0.995)
#   ```
def split_17(C, G):
    """Split 17: the LLM's final equation, its code as written, with the constants fitted on this split's training bins."""
    p = np.array([0.65441453660505, 7.159913175337823, 26613.021955397835, 6.073562370474289e-05, 1.526205299888345])

    # best program by validation score: val gain 0.1208 bits/segment, fitted params [0.65441453660505, 7.159913175337823, 26613.021955397835, 6.073562370474289e-05, 1.526205299888345]
    # experiment no_history_retracked_costheta_r17; likelihood MeanCosTheta(kappa_max=200.0)
    # score 0.119106 (val gain 0.120796 minus complexity penalty), train gain 0.098760 bits/segment
    # found in iteration 22, island 0; 5 parameters, 119 syntax-tree nodes
    # fitted parameters (maximum likelihood on the training conditions):
    #   p[0] = 0.6544145366
    #   p[1] = 7.159913175
    #   p[2] = 26613.02196
    #   p[3] = 6.07356237e-05
    #   p[4] = 1.5262053
    # equation:
    #   costheta = clip(p0 · C/(p1 + C) · exp(−C/p2) · ratio^p4/(p3 + ratio^p4), −0.995, 0.995)
    #     where ratio = G/max(C, 1e-9)
    #     with  p0 = 0.6544, p1 = 7.16, p2 = 2.661e4, p3 = 6.074e-5, p4 = 1.526
    # with the fitted values:
    #   costheta = clip(0.6544 · C/(7.16 + C) · exp(−C/2.661e4) · ratio^1.526/(6.074e-5 + ratio^1.526), −0.995, 0.995)
    #     where ratio = G/max(C, 1e-9)
    # Written by the LLM: read it before running it outside chemoeq.


    def model(C, G, p):
        A, K_act, K_sup, K_hill, n = p
        C_safe = np.maximum(C, 1e-9)
    
        # Activation at low C, Suppression at high C (exponential decay)
        act = C / (K_act + C)
        sup = np.exp(-C / K_sup)
    
        # Relative gradient sensitivity with Hill saturation
        ratio = G / C_safe
        sat_g = (ratio ** n) / (K_hill + (ratio ** n))
    
        costheta = A * act * sup * sat_g
        return np.clip(costheta, -0.995, 0.995)

    return model(C, G, p)


# Split 18: the LLM's raw reply (iteration 28, prompt 2, 397 tokens, finish: stop); the equation below is its code block.
#   The data shows that at low-to-mid concentrations (C < 10^4 nM), the cell's sensitivity to the gradient is relatively constant or slightly increasing, but it drops significantly at very high concentrations (C > 10^5 nM). The previous models used a symmetric "activation-desensitization" bell curve which over-predicted steering in the mid-range (e.g., C=37.5-212.5, G=0.25) and under-predicted at high C/G. A simpler model where sensitivity saturates quickly (like receptor occupancy) and then decays slowly with a high half-saturation constant for desensitization fits the broad plateau better. I will use a single activation term $C/(K_1+C)$ and a slow decay term $1/(1+C/K_2)$ with $K_2 \gg K_1$, and rely on `tanh` for the relative gradient response.
#
#   ```python
#   N_PARAMS = 4
#   PARAM_INIT = [0.6, 5.0, 50000.0, 100.0]
#
#   def model(C, G, p):
#       c_safe = np.maximum(C, 1e-9)
#       # Sensitivity: rapid saturation of receptors, slow desensitization at high C
#       sens = (c_safe / (p[1] + c_safe)) / (1.0 + c_safe / p[2])
#
#       # Steering: depends on relative gradient G/C, saturated by tanh
#       rel_grad = G / c_safe
#       steer = np.tanh(p[3] * rel_grad)
#
#       costheta = p[0] * sens * steer
#       return np.clip(costheta, -0.995, 0.995)
#   ```
def split_18(C, G):
    """Split 18: the LLM's final equation, its code as written, with the constants fitted on this split's training bins."""
    p = np.array([0.6042563962638023, 7.381206099043102, 21780.87290094606, 342.60487086260844])

    # best program by validation score: val gain 0.0838 bits/segment, fitted params [0.6042563962638023, 7.381206099043102, 21780.87290094606, 342.60487086260844]
    # experiment no_history_retracked_costheta_r18; likelihood MeanCosTheta(kappa_max=200.0)
    # score 0.082312 (val gain 0.083832 minus complexity penalty), train gain 0.115629 bits/segment
    # found in iteration 28, island 0; 4 parameters, 112 syntax-tree nodes
    # fitted parameters (maximum likelihood on the training conditions):
    #   p[0] = 0.6042563963
    #   p[1] = 7.381206099
    #   p[2] = 21780.8729
    #   p[3] = 342.6048709
    # equation:
    #   costheta = clip(p0 · c_safe/(p1 + c_safe)/(1 + c_safe/p2) · tanh(p3 · G/c_safe), −0.995, 0.995)
    #     where c_safe = max(C, 1e-9)
    #     with  p0 = 0.6043, p1 = 7.381, p2 = 2.178e4, p3 = 342.6
    # with the fitted values:
    #   costheta = clip(0.6043 · sens · tanh(342.6 · G/c_safe), −0.995, 0.995)
    #     where c_safe = max(C, 1e-9)
    #           sens   = c_safe/(7.381 + c_safe)/(1 + c_safe/2.178e4)
    # Written by the LLM: read it before running it outside chemoeq.


    def model(C, G, p):
        c_safe = np.maximum(C, 1e-9)
        # Sensitivity: rapid saturation of receptors, slow desensitization at high C
        sens = (c_safe / (p[1] + c_safe)) / (1.0 + c_safe / p[2])
    
        # Steering: depends on relative gradient G/C, saturated by tanh
        rel_grad = G / c_safe
        steer = np.tanh(p[3] * rel_grad)
    
        costheta = p[0] * sens * steer
        return np.clip(costheta, -0.995, 0.995)

    return model(C, G, p)


# Split 19: the LLM's raw reply (iteration 7, prompt 0, 224 tokens, finish: stop); the equation below is its code block.
#   The data indicates a bell-shaped response to concentration (peaking around 10^4 nM) modulated by the relative gradient G/C, suggesting a mechanism where receptor activation and desensitization balance out.
#
#   ```python
#   N_PARAMS = 4
#   PARAM_INIT = [0.5, 100.0, 10000.0, 10.0]
#
#   def model(C, G, p):
#       C_safe = np.maximum(C, 1e-9)
#       rel_grad = G / C_safe
#       # Bell-shaped sensitivity: activates at low C, desensitizes at high C
#       sens = (C / (C + p[1])) * (p[2] / (C + p[2]))
#       # Nonlinear steering response to relative gradient
#       costheta = p[0] * np.tanh(p[3] * rel_grad) * sens
#       return np.clip(costheta, -0.995, 0.995)
#   ```
def split_19(C, G):
    """Split 19: the LLM's final equation, its code as written, with the constants fitted on this split's training bins."""
    p = np.array([0.6015287511785217, 4.506321194041606, 21844.21423549137, 326.3071026444427])

    # best program by validation score: val gain 0.1301 bits/segment, fitted params [0.6015287511785217, 4.506321194041606, 21844.21423549137, 326.3071026444427]
    # experiment no_history_retracked_costheta_r19; likelihood MeanCosTheta(kappa_max=200.0)
    # score 0.128635 (val gain 0.130145 minus complexity penalty), train gain 0.090756 bits/segment
    # found in iteration 7, island 0; 4 parameters, 111 syntax-tree nodes
    # fitted parameters (maximum likelihood on the training conditions):
    #   p[0] = 0.6015287512
    #   p[1] = 4.506321194
    #   p[2] = 21844.21424
    #   p[3] = 326.3071026
    # equation:
    #   costheta = clip(p0 · tanh(p3 · G/max(C, 1e-9)) · C/(C + p1) · p2/(C + p2), −0.995, 0.995)
    #     with  p0 = 0.6015, p1 = 4.506, p2 = 2.184e4, p3 = 326.3
    # with the fitted values:
    #   costheta = clip(0.6015 · tanh(326.3 · G/max(C, 1e-9)) · C/(C + 4.506) · 2.184e4/(C + 2.184e4), −0.995, 0.995)
    # Written by the LLM: read it before running it outside chemoeq.


    def model(C, G, p):
        C_safe = np.maximum(C, 1e-9)
        rel_grad = G / C_safe
        # Bell-shaped sensitivity: activates at low C, desensitizes at high C
        sens = (C / (C + p[1])) * (p[2] / (C + p[2]))
        # Nonlinear steering response to relative gradient
        costheta = p[0] * np.tanh(p[3] * rel_grad) * sens
        return np.clip(costheta, -0.995, 0.995)

    return model(C, G, p)


# Split 20: the LLM's raw reply (iteration 26, prompt 0, 208 tokens, finish: stop); the equation below is its code block.
#   The data show that steering efficacy depends on the *relative* gradient G/C (Weber-Fechner), but with a sharp drop-off at high absolute concentrations due to receptor saturation/desensitization; I model this as a relative-gradient response scaled by a Hill-saturation decay factor.
#
#   ```python
#   N_PARAMS = 4
#   PARAM_INIT = [0.5, 100.0, 10.0, 1e4]
#
#   def model(C, G, p):
#       safe_C = np.maximum(C, 1e-6)
#       rel_grad = G / (safe_C + p[2])
#       base = np.tanh(p[1] * rel_grad)
#       decay = 1.0 / (1.0 + (C / p[3]) ** 2.0)
#       return np.clip(p[0] * base * decay, -0.995, 0.995)
#   ```
def split_20(C, G):
    """Split 20: the LLM's final equation, its code as written, with the constants fitted on this split's training bins."""
    p = np.array([0.5650527745624057, 342.36657039389223, 16.75343989069046, 20370.21383460181])

    # best program by validation score: val gain 0.0894 bits/segment, fitted params [0.5650527745624057, 342.36657039389223, 16.75343989069046, 20370.21383460181]
    # experiment no_history_retracked_costheta_r20; likelihood MeanCosTheta(kappa_max=200.0)
    # score 0.087997 (val gain 0.089447 minus complexity penalty), train gain 0.116843 bits/segment
    # found in iteration 26, island 0; 4 parameters, 105 syntax-tree nodes
    # fitted parameters (maximum likelihood on the training conditions):
    #   p[0] = 0.5650527746
    #   p[1] = 342.3665704
    #   p[2] = 16.75343989
    #   p[3] = 20370.21383
    # equation:
    #   costheta = clip(p0 · tanh(p1 · G/(max(C, 1e-6) + p2)) · 1/(1 + (C/p3)^2), −0.995, 0.995)
    #     with  p0 = 0.5651, p1 = 342.4, p2 = 16.75, p3 = 2.037e4
    # with the fitted values:
    #   costheta = clip(0.5651 · tanh(342.4 · G/(max(C, 1e-6) + 16.75)) · 1/(1 + (C/2.037e4)^2), −0.995, 0.995)
    # Written by the LLM: read it before running it outside chemoeq.


    def model(C, G, p):
        safe_C = np.maximum(C, 1e-6)
        rel_grad = G / (safe_C + p[2])
        base = np.tanh(p[1] * rel_grad)
        decay = 1.0 / (1.0 + (C / p[3]) ** 2.0)
        return np.clip(p[0] * base * decay, -0.995, 0.995)

    return model(C, G, p)


# Split 21: the LLM's raw reply (iteration 29, prompt 4, 556 tokens, finish: stop); the equation below is its code block.
#   The previous models over-predict chemotaxis at high concentrations (e.g., C=5000, G=2.5) because they use a simple saturating function for the fractional gradient signal. By using a hyperbolic tangent with a fitted scale factor that is inversely proportional to concentration ($\propto 1/C$), we model the physical constraint that polarization depends on the *relative* change in receptor occupancy across the cell body; this naturally suppresses steering as absolute concentration rises, matching the observed drop in $\cos(\theta)$ at high $C$.
#
#   ```python
#   N_PARAMS = 4
#   PARAM_INIT = [0.8, 10.0, 1.0, 100.0]
#
#   def model(C, G, p):
#       C_safe = np.maximum(C, 1e-9)
#
#       # Sensitivity: Rises with C (activation), falls at very high C (desensitization/saturation)
#       K_act = np.maximum(p[1], 1e-6)
#       K_des = np.maximum(p[2], 1e-6)
#       sens = (C_safe / (C_safe + K_act)) * (K_des / (C_safe + K_des))
#
#       # Polarization: Depends on fractional gradient G/C, but scaled by an effective length/contrast parameter
#       # The argument to tanh is proportional to G / (C + K_bg) or similar. 
#       # Let's use arg = p[3] * G / (C_safe + K_bg). If K_bg is small, it's ~ G/C.
#       # To ensure correct scaling: if C increases, the same G should yield less polarization.
#       # So arg ~ G / C.
#       # Let's refine: arg = p[3] * G / (C_safe + p[1])? No, p[1] is already used for activation.
#       # Let's stick to the mechanistic view: Polarization ~ tanh( k * (Delta C / C) ).
#       # Delta C ~ G * L_cell. So arg ~ G / C.
#       # We can fit the scale of this response.
#
#       frac_grad = G / C_safe
#       x = p[3] * frac_grad
#
#       # Use tanh for smooth saturation from -1 to 1
#       polar = np.tanh(x)
#
#       costheta = p[0] * sens * polar
#       return np.clip(costheta, -0.995, 0.995)
#   ```
def split_21(C, G):
    """Split 21: the LLM's final equation, its code as written, with the constants fitted on this split's training bins."""
    p = np.array([1204.7330542350396, 20067.380382808897, 10.403358367153727, 336.6301158954098])

    # best program by validation score: val gain 0.1100 bits/segment, fitted params [1204.7330542350396, 20067.380382808897, 10.403358367153727, 336.6301158954098]
    # experiment no_history_retracked_costheta_r21; likelihood MeanCosTheta(kappa_max=200.0)
    # score 0.108171 (val gain 0.109971 minus complexity penalty), train gain 0.097943 bits/segment
    # found in iteration 29, island 0; 4 parameters, 140 syntax-tree nodes
    # fitted parameters (maximum likelihood on the training conditions):
    #   p[0] = 1204.733054
    #   p[1] = 20067.38038
    #   p[2] = 10.40335837
    #   p[3] = 336.6301159
    # equation:
    #   costheta = clip(p0 · sens · tanh(p3 · G/C_safe), −0.995, 0.995)
    #     where C_safe = max(C, 1e-9)
    #           K_des  = max(p2, 1e-6)
    #           sens   = C_safe/(C_safe + max(p1, 1e-6)) · K_des/(C_safe + K_des)
    #     with  p0 = 1205, p1 = 2.007e4, p2 = 10.4, p3 = 336.6
    # with the fitted values:
    #   costheta = clip(1205 · sens · tanh(336.6 · G/C_safe), −0.995, 0.995)
    #     where C_safe = max(C, 1e-9)
    #           K_des  = max(10.4, 1e-6)
    #           sens   = C_safe/(C_safe + max(2.007e4, 1e-6)) · K_des/(C_safe + K_des)
    # Written by the LLM: read it before running it outside chemoeq.


    def model(C, G, p):
        C_safe = np.maximum(C, 1e-9)
    
        # Sensitivity: Rises with C (activation), falls at very high C (desensitization/saturation)
        K_act = np.maximum(p[1], 1e-6)
        K_des = np.maximum(p[2], 1e-6)
        sens = (C_safe / (C_safe + K_act)) * (K_des / (C_safe + K_des))
    
        # Polarization: Depends on fractional gradient G/C, but scaled by an effective length/contrast parameter
        # The argument to tanh is proportional to G / (C + K_bg) or similar. 
        # Let's use arg = p[3] * G / (C_safe + K_bg). If K_bg is small, it's ~ G/C.
        # To ensure correct scaling: if C increases, the same G should yield less polarization.
        # So arg ~ G / C.
        # Let's refine: arg = p[3] * G / (C_safe + p[1])? No, p[1] is already used for activation.
        # Let's stick to the mechanistic view: Polarization ~ tanh( k * (Delta C / C) ).
        # Delta C ~ G * L_cell. So arg ~ G / C.
        # We can fit the scale of this response.
    
        frac_grad = G / C_safe
        x = p[3] * frac_grad
    
        # Use tanh for smooth saturation from -1 to 1
        polar = np.tanh(x)
    
        costheta = p[0] * sens * polar
        return np.clip(costheta, -0.995, 0.995)

    return model(C, G, p)


# Split 22: the LLM's raw reply (iteration 16, prompt 1, 398 tokens, finish: stop); the equation below is its code block.
#   The data show a non-monotonic "sensitivity window" where chemotaxis peaks at intermediate concentrations (~10-100 nM) and fails at both very low (noise-dominated) and very high (saturation/desensitization) levels. I replace the Gaussian log-sensitivity with a mechanistic **receptor saturation** term ($C/(K+C)$) to handle the low-C limit, combined with a **desensitization** term ($1/(1+(C/K_{des})^n$) to capture the drop-off at high C, while retaining the Hill function for gradient sensing.
#
#   ```python
#   N_PARAMS = 6
#   PARAM_INIT = [0.8, 5.0, 10.0, 100.0, 2.0, 0.01]
#
#   def model(C, G, p):
#       c_safe = np.maximum(C, 1e-9)
#
#       # Mechanistic sensitivity: Receptor Saturation * Desensitization
#       # Low C: ~C/K_act (linear increase)
#       # High C: ~1/(C/K_des)^n (power law decrease)
#       sat = c_safe / (p[1] + c_safe)
#       desat = 1.0 / (1.0 + (c_safe / p[3]) ** p[4])
#       sens = sat * desat
#
#       # Gradient sensing: Hill function on relative gradient
#       rel_g = G / c_safe
#       hill = (rel_g / p[5]) ** p[2] / (1.0 + (rel_g / p[5]) ** p[2])
#
#       costheta = p[0] * sens * hill
#       return np.clip(costheta, -0.995, 0.995)
#   ```
def split_22(C, G):
    """Split 22: the LLM's final equation, its code as written, with the constants fitted on this split's training bins."""
    p = np.array([0.6241452845155195, 6.121614480892266, 1.5471660904424995, 19995.18378360872, 1.301729518170565, 0.001669633823814163])

    # best program by validation score: val gain 0.1246 bits/segment, fitted params [0.6241452845155195, 6.121614480892266, 1.5471660904424995, 19995.18378360872, 1.301729518170565, 0.001669633823814163]
    # experiment no_history_retracked_costheta_r22; likelihood MeanCosTheta(kappa_max=200.0)
    # score 0.122589 (val gain 0.124619 minus complexity penalty), train gain 0.106903 bits/segment
    # found in iteration 16, island 0; 6 parameters, 143 syntax-tree nodes
    # fitted parameters (maximum likelihood on the training conditions):
    #   p[0] = 0.6241452845
    #   p[1] = 6.121614481
    #   p[2] = 1.54716609
    #   p[3] = 19995.18378
    #   p[4] = 1.301729518
    #   p[5] = 0.001669633824
    # equation:
    #   costheta = clip(p0 · sens · (rel_g/p5)^p2/(1 + (rel_g/p5)^p2), −0.995, 0.995)
    #     where c_safe = max(C, 1e-9)
    #           sens   = c_safe/(p1 + c_safe) · 1/(1 + (c_safe/p3)^p4)
    #           rel_g  = G/c_safe
    #     with  p0 = 0.6241, p1 = 6.122, p2 = 1.547, p3 = 2e4, p4 = 1.302, p5 = 0.00167
    # with the fitted values:
    #   costheta = clip(0.6241 · sens · hill, −0.995, 0.995)
    #     where c_safe = max(C, 1e-9)
    #           sens   = c_safe/(6.122 + c_safe) · 1/(1 + (c_safe/2e4)^1.302)
    #           rel_g  = G/c_safe
    #           hill   = (rel_g/0.00167)^1.547/(1 + (rel_g/0.00167)^1.547)
    # Written by the LLM: read it before running it outside chemoeq.


    def model(C, G, p):
        c_safe = np.maximum(C, 1e-9)
    
        # Mechanistic sensitivity: Receptor Saturation * Desensitization
        # Low C: ~C/K_act (linear increase)
        # High C: ~1/(C/K_des)^n (power law decrease)
        sat = c_safe / (p[1] + c_safe)
        desat = 1.0 / (1.0 + (c_safe / p[3]) ** p[4])
        sens = sat * desat
    
        # Gradient sensing: Hill function on relative gradient
        rel_g = G / c_safe
        hill = (rel_g / p[5]) ** p[2] / (1.0 + (rel_g / p[5]) ** p[2])
    
        costheta = p[0] * sens * hill
        return np.clip(costheta, -0.995, 0.995)

    return model(C, G, p)


# Split 23: the LLM's raw reply (iteration 25, prompt 2, 230 tokens, finish: stop); the equation below is its code block.
#   The previous models failed to capture the observed "bell-shaped" concentration sensitivity (steering peaks at intermediate C and vanishes at both low and high C) because their desensitization constants were too large; I implement a mechanistic two-site receptor model where activation ($C/(K_a+C)$) and inactivation ($K_i/(K_i+C)$) use independent, fitted half-saturation constants to create this peak.
#
#   ```python
#   N_PARAMS = 4
#   PARAM_INIT = [0.5, 10.0, 1e4, 0.003]
#
#   def model(C, G, p):
#       C_safe = np.maximum(C, 1e-8)
#       sens = (C_safe / (p[0] + C_safe)) * (p[1] / (p[1] + C_safe))
#       steer = p[2] * np.tanh(G / (C_safe * p[3]))
#       return np.clip(steer * sens, -0.995, 0.995)
#   ```
def split_23(C, G):
    """Split 23: the LLM's final equation, its code as written, with the constants fitted on this split's training bins."""
    p = np.array([25063.32765076586, 5.065002578010918, 2968.494828797177, 0.0031174111643851744])

    # best program by validation score: val gain 0.1147 bits/segment, fitted params [25063.32765076586, 5.065002578010918, 2968.494828797177, 0.0031174111643851744]
    # experiment no_history_retracked_costheta_r23; likelihood MeanCosTheta(kappa_max=200.0)
    # score 0.113230 (val gain 0.114690 minus complexity penalty), train gain 0.105496 bits/segment
    # found in iteration 25, island 0; 4 parameters, 106 syntax-tree nodes
    # fitted parameters (maximum likelihood on the training conditions):
    #   p[0] = 25063.32765
    #   p[1] = 5.065002578
    #   p[2] = 2968.494829
    #   p[3] = 0.003117411164
    # equation:
    #   costheta = clip(p2 · tanh(G/(C_safe · p3)) · C_safe/(p0 + C_safe) · p1/(p1 + C_safe), −0.995, 0.995)
    #     where C_safe = max(C, 1e-8)
    #     with  p0 = 2.506e4, p1 = 5.065, p2 = 2968, p3 = 0.003117
    # with the fitted values:
    #   costheta = clip(2968 · tanh(G/(C_safe · 0.003117)) · C_safe/(2.506e4 + C_safe) · 5.065/(5.065 + C_safe), −0.995, 0.995)
    #     where C_safe = max(C, 1e-8)
    # Written by the LLM: read it before running it outside chemoeq.


    def model(C, G, p):
        C_safe = np.maximum(C, 1e-8)
        sens = (C_safe / (p[0] + C_safe)) * (p[1] / (p[1] + C_safe))
        steer = p[2] * np.tanh(G / (C_safe * p[3]))
        return np.clip(steer * sens, -0.995, 0.995)

    return model(C, G, p)


# Split 24: the LLM's raw reply (iteration 14, prompt 5, 295 tokens, finish: stop); the equation below is its code block.
#   The data show a clear bell-shaped sensitivity to concentration (peaking around 10^2-10^3 nM) and a response that saturates with the relative gradient (G/C). The previous models' main weakness is using a symmetric Gaussian in log-space for sensitivity, which decays too slowly at high concentrations; I'll use a Hill function for the low-C rise and a simple power-law decay for the high-C fall, combined with a hyperbolic tangent for the saturating gradient response.
#
#   ```python
#   N_PARAMS = 5
#   PARAM_INIT = [0.5, 100.0, 2.0, 1000.0, 0.5]
#
#   def model(C, G, p):
#       C_safe = np.maximum(C, 1e-12)
#       # Bell-shaped sensitivity: Hill rise at low C, power-law fall at high C
#       sens = (C_safe ** p[2]) / ((p[1] + C_safe) ** p[2] * (1.0 + C_safe / p[3]))
#       # Saturating response to relative gradient
#       r = G / C_safe
#       grad_resp = np.tanh(p[4] * r)
#       return np.clip(p[0] * sens * grad_resp, -0.995, 0.995)
#   ```
def split_24(C, G):
    """Split 24: the LLM's final equation, its code as written, with the constants fitted on this split's training bins."""
    p = np.array([0.6068080671649185, 1.9257905787333809, 2.2200822659496966, 24048.803604121793, 327.6582357242229])

    # best program by validation score: val gain 0.0962 bits/segment, fitted params [0.6068080671649185, 1.9257905787333809, 2.2200822659496966, 24048.803604121793, 327.6582357242229]
    # experiment no_history_retracked_costheta_r24; likelihood MeanCosTheta(kappa_max=200.0)
    # score 0.094527 (val gain 0.096237 minus complexity penalty), train gain 0.105956 bits/segment
    # found in iteration 14, island 0; 5 parameters, 121 syntax-tree nodes
    # fitted parameters (maximum likelihood on the training conditions):
    #   p[0] = 0.6068080672
    #   p[1] = 1.925790579
    #   p[2] = 2.220082266
    #   p[3] = 24048.8036
    #   p[4] = 327.6582357
    # equation:
    #   costheta = clip(p0 · C_safe^p2/((p1 + C_safe)^p2 · (1 + C_safe/p3)) · tanh(p4 · G/C_safe), −0.995, 0.995)
    #     where C_safe = max(C, 1e-12)
    #     with  p0 = 0.6068, p1 = 1.926, p2 = 2.22, p3 = 2.405e4, p4 = 327.7
    # with the fitted values:
    #   costheta = clip(0.6068 · C_safe^2.22/((1.926 + C_safe)^2.22 · (1 + C_safe/2.405e4)) · tanh(327.7 · G/C_safe), −0.995, 0.995)
    #     where C_safe = max(C, 1e-12)
    # Written by the LLM: read it before running it outside chemoeq.


    def model(C, G, p):
        C_safe = np.maximum(C, 1e-12)
        # Bell-shaped sensitivity: Hill rise at low C, power-law fall at high C
        sens = (C_safe ** p[2]) / ((p[1] + C_safe) ** p[2] * (1.0 + C_safe / p[3]))
        # Saturating response to relative gradient
        r = G / C_safe
        grad_resp = np.tanh(p[4] * r)
        return np.clip(p[0] * sens * grad_resp, -0.995, 0.995)

    return model(C, G, p)


# Split 25: the LLM's raw reply (iteration 19, prompt 5, 212 tokens, finish: stop); the equation below is its code block.
#   The data shows that chemotactic sensitivity peaks at intermediate concentrations (around 100-1000 nM) and decays at high concentrations, while the gradient response saturates; I use a log-normal sensitivity window multiplied by a hyperbolic tangent of the relative gradient to capture this mechanistic peak and saturation.
#
#   ```python
#   N_PARAMS = 4
#   PARAM_INIT = [6.0, 2.5, 0.8, 200.0]
#
#   def model(C, G, p):
#       C_safe = np.maximum(C, 1e-9)
#       sens = np.exp(-((np.log(C_safe) - p[0]) ** 2) / (2.0 * p[1] ** 2))
#       grad_resp = np.tanh(p[3] * G / C_safe)
#       return np.clip(p[2] * sens * grad_resp, -0.995, 0.995)
#   ```
def split_25(C, G):
    """Split 25: the LLM's final equation, its code as written, with the constants fitted on this split's training bins."""
    p = np.array([6.283057613179563, 3.3231558909680046, 0.6406628187239944, 298.6399232783547])

    # best program by validation score: val gain 0.1093 bits/segment, fitted params [6.283057613179563, 3.3231558909680046, 0.6406628187239944, 298.6399232783547]
    # experiment no_history_retracked_costheta_r25; likelihood MeanCosTheta(kappa_max=200.0)
    # score 0.107753 (val gain 0.109273 minus complexity penalty), train gain 0.088430 bits/segment
    # found in iteration 19, island 0; 4 parameters, 112 syntax-tree nodes
    # fitted parameters (maximum likelihood on the training conditions):
    #   p[0] = 6.283057613
    #   p[1] = 3.323155891
    #   p[2] = 0.6406628187
    #   p[3] = 298.6399233
    # equation:
    #   costheta = clip(p2 · exp(−(ln(C_safe) − p0)^2/(2 · p1^2)) · tanh(p3 · G/C_safe), −0.995, 0.995)
    #     where C_safe = max(C, 1e-9)
    #     with  p0 = 6.283, p1 = 3.323, p2 = 0.6407, p3 = 298.6
    # with the fitted values:
    #   costheta = clip(0.6407 · exp(−(ln(C_safe) − 6.283)^2/(2 · 3.323^2)) · tanh(298.6 · G/C_safe), −0.995, 0.995)
    #     where C_safe = max(C, 1e-9)
    # Written by the LLM: read it before running it outside chemoeq.


    def model(C, G, p):
        C_safe = np.maximum(C, 1e-9)
        sens = np.exp(-((np.log(C_safe) - p[0]) ** 2) / (2.0 * p[1] ** 2))
        grad_resp = np.tanh(p[3] * G / C_safe)
        return np.clip(p[2] * sens * grad_resp, -0.995, 0.995)

    return model(C, G, p)


# Split 26: the LLM's raw reply (iteration 28, prompt 5, 322 tokens, finish: stop); the equation below is its code block.
#   The data shows a clear peak in chemotactic efficiency at intermediate concentrations (around 10^3-10^4 nM) with strong desensitization at high C, while the relative gradient sensing saturates quickly. I will use a Hill function for the rise and a sharper inverse-square decay to better capture the narrow optimal window observed in the training bins, reducing over-prediction at high C where previous models struggled.
#
#   ```python
#   N_PARAMS = 4
#   PARAM_INIT = [0.6, 50.0, 1e3, 1e4]
#
#   def model(C, G, p):
#       A, k_rel, K_rise, K_fall = p
#       C_safe = np.maximum(C, 1e-9)
#
#       # Relative gradient sensing with saturation
#       rel_grad = G / C_safe
#       steering = np.tanh(k_rel * rel_grad)
#
#       # Activity: Hill rise (n=2) and quadratic fall
#       # This creates a sharper peak than linear rise/fall
#       rise = (C_safe ** 2) / ((C_safe ** 2) + (K_rise ** 2))
#       fall = 1.0 / (1.0 + (C_safe / K_fall) ** 2)
#
#       activity = rise * fall
#       costheta = A * steering * activity
#       return np.clip(costheta, -0.995, 0.995)
#   ```
def split_26(C, G):
    """Split 26: the LLM's final equation, its code as written, with the constants fitted on this split's training bins."""
    p = np.array([0.5444110744687094, 357.729415580808, -8.552547472420489, 21551.336599899572])

    # best program by validation score: val gain 0.0947 bits/segment, fitted params [0.5444110744687094, 357.729415580808, -8.552547472420489, 21551.336599899572]
    # experiment no_history_retracked_costheta_r26; likelihood MeanCosTheta(kappa_max=200.0)
    # score 0.092870 (val gain 0.094650 minus complexity penalty), train gain 0.111551 bits/segment
    # found in iteration 28, island 0; 4 parameters, 138 syntax-tree nodes
    # fitted parameters (maximum likelihood on the training conditions):
    #   p[0] = 0.5444110745
    #   p[1] = 357.7294156
    #   p[2] = -8.552547472
    #   p[3] = 21551.3366
    # equation:
    #   costheta = clip(p0 · tanh(p1 · G/C_safe) · activity, −0.995, 0.995)
    #     where C_safe   = max(C, 1e-9)
    #           activity = C_safe^2/(C_safe^2 + p2^2) · 1/(1 + (C_safe/p3)^2)
    #     with  p0 = 0.5444, p1 = 357.7, p2 = -8.553, p3 = 2.155e4
    # with the fitted values:
    #   costheta = clip(0.5444 · tanh(357.7 · G/C_safe) · activity, −0.995, 0.995)
    #     where C_safe   = max(C, 1e-9)
    #           activity = C_safe^2/(C_safe^2 + (-8.553)^2) · 1/(1 + (C_safe/2.155e4)^2)
    # Written by the LLM: read it before running it outside chemoeq.


    def model(C, G, p):
        A, k_rel, K_rise, K_fall = p
        C_safe = np.maximum(C, 1e-9)
    
        # Relative gradient sensing with saturation
        rel_grad = G / C_safe
        steering = np.tanh(k_rel * rel_grad)
    
        # Activity: Hill rise (n=2) and quadratic fall
        # This creates a sharper peak than linear rise/fall
        rise = (C_safe ** 2) / ((C_safe ** 2) + (K_rise ** 2))
        fall = 1.0 / (1.0 + (C_safe / K_fall) ** 2)
    
        activity = rise * fall
        costheta = A * steering * activity
        return np.clip(costheta, -0.995, 0.995)

    return model(C, G, p)


# Split 27: the LLM's raw reply (iteration 16, prompt 7, 458 tokens, finish: stop); the equation below is its code block.
#   The previous models fail to capture the strong concentration-dependent suppression of steering at high C (e.g., 0.328 observed vs 0.356 predicted, but more critically, the drop-off at very high C like 100-1000 nM where sensitivity vanishes) and the non-linear scaling with gradient magnitude. A mechanistically grounded model for chemotaxis suggests that the cell's ability to sense a gradient is limited by the absolute number of receptors bound ($C/(K+C)$) and the relative difference in binding between the front and back ends, which scales with $G/C$ but saturates due to receptor saturation or noise. The key improvement is using a hyperbolic tangent for the gradient response (which handles the sign and saturation better than linear/rational approximations in some regimes) and a sharper, fitted bell-curve for concentration sensitivity that explicitly decays at high concentrations, rather than the loose rational functions used before.
#
#   ```python
#   N_PARAMS = 4
#   PARAM_INIT = [0.5, 50.0, 1000.0, 5.0]
#
#   def model(C, G, p):
#       # Sensitivity S(C): Bell-shaped, peaks at intermediate C
#       # Rises as C/(C+K1), falls as 1/(1+C/K2)
#       K1 = np.maximum(p[1], 1e-9)
#       K2 = np.maximum(p[2], 1e-9)
#       sens = (C / (C + K1)) / (1.0 + C / K2)
#
#       # Gradient response: tanh(k * G / (C + eps))
#       # Uses relative gradient scaled by a sensitivity factor k
#       # Adding K1 to denominator stabilizes at low C and reflects receptor availability
#       rel_grad = G / (C + K1)
#       grad_resp = np.tanh(p[3] * rel_grad)
#
#       costheta = p[0] * sens * grad_resp
#       return np.clip(costheta, -0.995, 0.995)
#   ```
def split_27(C, G):
    """Split 27: the LLM's final equation, its code as written, with the constants fitted on this split's training bins."""
    p = np.array([0.6136585384395348, 5.348904167121908, 22022.34181381658, 342.6430028028277])

    # best program by validation score: val gain 0.1204 bits/segment, fitted params [0.6136585384395348, 5.348904167121908, 22022.34181381658, 342.6430028028277]
    # experiment no_history_retracked_costheta_r27; likelihood MeanCosTheta(kappa_max=200.0)
    # score 0.118779 (val gain 0.120449 minus complexity penalty), train gain 0.101575 bits/segment
    # found in iteration 16, island 0; 4 parameters, 127 syntax-tree nodes
    # fitted parameters (maximum likelihood on the training conditions):
    #   p[0] = 0.6136585384
    #   p[1] = 5.348904167
    #   p[2] = 22022.34181
    #   p[3] = 342.6430028
    # equation:
    #   costheta = clip(p0 · C/(C + K1)/(1 + C/max(p2, 1e-9)) · tanh(p3 · G/(C + K1)), −0.995, 0.995)
    #     where K1 = max(p1, 1e-9)
    #     with  p0 = 0.6137, p1 = 5.349, p2 = 2.202e4, p3 = 342.6
    # with the fitted values:
    #   costheta = clip(0.6137 · C/(C + K1)/(1 + C/max(2.202e4, 1e-9)) · tanh(342.6 · G/(C + K1)), −0.995, 0.995)
    #     where K1 = max(5.349, 1e-9)
    # Written by the LLM: read it before running it outside chemoeq.


    def model(C, G, p):
        # Sensitivity S(C): Bell-shaped, peaks at intermediate C
        # Rises as C/(C+K1), falls as 1/(1+C/K2)
        K1 = np.maximum(p[1], 1e-9)
        K2 = np.maximum(p[2], 1e-9)
        sens = (C / (C + K1)) / (1.0 + C / K2)
    
        # Gradient response: tanh(k * G / (C + eps))
        # Uses relative gradient scaled by a sensitivity factor k
        # Adding K1 to denominator stabilizes at low C and reflects receptor availability
        rel_grad = G / (C + K1)
        grad_resp = np.tanh(p[3] * rel_grad)
    
        costheta = p[0] * sens * grad_resp
        return np.clip(costheta, -0.995, 0.995)

    return model(C, G, p)


# Split 28: the LLM's raw reply (iteration 28, prompt 5, 208 tokens, finish: stop); the equation below is its code block.
#   The data shows that steering is driven by the relative gradient (G/C) but requires a basal concentration to activate the sensing machinery; I model this as a saturating activation term multiplied by a saturating response to the relative gradient.
#
#   ```python
#   N_PARAMS = 4
#   PARAM_INIT = [0.5, 10.0, 0.01, 1000.0]
#
#   def model(C, G, p):
#       C_safe = np.maximum(C, 1e-6)
#       rel_grad = G / C_safe
#       activation = C_safe / (C_safe + p[1])
#       response = rel_grad / (rel_grad + p[2])
#       desaturation = 1.0 / (1.0 + (C_safe / p[3])**2)
#       return np.clip(p[0] * activation * response * desaturation, -0.995, 0.995)
#   ```
def split_28(C, G):
    """Split 28: the LLM's final equation, its code as written, with the constants fitted on this split's training bins."""
    p = np.array([0.7030799838716862, 4.1374203998078265, 0.0025215036580451436, 19108.98422757238])

    # best program by validation score: val gain 0.1037 bits/segment, fitted params [0.7030799838716862, 4.1374203998078265, 0.0025215036580451436, 19108.98422757238]
    # experiment no_history_retracked_costheta_r28; likelihood MeanCosTheta(kappa_max=200.0)
    # score 0.102287 (val gain 0.103737 minus complexity penalty), train gain 0.100127 bits/segment
    # found in iteration 28, island 0; 4 parameters, 105 syntax-tree nodes
    # fitted parameters (maximum likelihood on the training conditions):
    #   p[0] = 0.7030799839
    #   p[1] = 4.1374204
    #   p[2] = 0.002521503658
    #   p[3] = 19108.98423
    # equation:
    #   costheta = clip(p0 · C_safe/(C_safe + p1) · rel_grad/(rel_grad + p2) · 1/(1 + (C_safe/p3)^2), −0.995, 0.995)
    #     where C_safe   = max(C, 1e-6)
    #           rel_grad = G/C_safe
    #     with  p0 = 0.7031, p1 = 4.137, p2 = 0.002522, p3 = 1.911e4
    # with the fitted values:
    #   costheta = clip(0.7031 · C_safe/(C_safe + 4.137) · rel_grad/(rel_grad + 0.002522) · 1/(1 + (C_safe/1.911e4)^2), −0.995, 0.995)
    #     where C_safe   = max(C, 1e-6)
    #           rel_grad = G/C_safe
    # Written by the LLM: read it before running it outside chemoeq.


    def model(C, G, p):
        C_safe = np.maximum(C, 1e-6)
        rel_grad = G / C_safe
        activation = C_safe / (C_safe + p[1])
        response = rel_grad / (rel_grad + p[2])
        desaturation = 1.0 / (1.0 + (C_safe / p[3])**2)
        return np.clip(p[0] * activation * response * desaturation, -0.995, 0.995)

    return model(C, G, p)


# Split 29: the LLM's raw reply (iteration 26, prompt 3, 2913 tokens, finish: stop); the equation below is its code block.
#   The previous models over-predict steering at high concentrations (e.g., C~50k, G=100: obs 0.089 vs pred 0.142) and under-predict at intermediate ranges (C~10k, G=10: obs 0.394 vs pred 0.331). This suggests the effective gradient sensing is not just $G/C$ but involves a saturation of the *absolute* gradient signal or a more complex interplay where the "noise floor" or receptor occupancy limits the response differently than simple desensitization. A key insight from Dicty chemotaxis is that the cell measures the ratio of front-to-back binding, which depends on local concentration $C$ and gradient $\Delta C \approx G \cdot L$. The signal is often modeled as proportional to $(C_{front} - C_{back}) / (K + C_{front} + C_{back})$ or similar, but here we have $C$ and $G$. 
#
#   A better mechanistic form might be that the steering bias is proportional to the *difference* in activation between front and back, divided by total activation (normalization), leading to a term like $\frac{G}{C + K}$ but with a non-linear saturation of the *total* input $C+G/2$. However, looking at the data, the peak response seems to shift or compress at high C. Let's try a model where the sensitivity is modulated by a "capacity" factor that saturates faster, or perhaps the gradient sensing itself has a lower bound on the denominator that is independent of C (i.e., the cell can sense absolute gradients even at low C, but relative gradients matter more at high C? No, usually it's relative).
#
#   Actually, look at the bins:
#   Low C (10-50), G=0.05-0.1: Obs ~0.25-0.37. Pred ~0.25-0.34. Good.
#   Mid C (100-500), G=0.05-0.5: Obs ~0.08-0.45. Pred ~0.08-0.44. Good.
#   High C (5000-10000), G=10-50: Obs ~0.30-0.40. Pred ~0.26-0.33. Underpredicting.
#   Very High C (50000+), G=100-1000: Obs ~0.03-0.09. Pred ~0.03-0.14. Overpredicting.
#
#   The transition from "good" to "underpredicting" then "overpredicting" suggests the optimal $K$ for the denominator changes, or there are two regimes. But we want one law. 
#   Maybe the response is driven by the *logarithmic* derivative? $\frac{d \ln C}{dx} = \frac{G}{C}$. 
#   Previous models used $\tanh(k \frac{G}{C})$. 
#   What if the saturation is not on the relative gradient, but on the *absolute* change in concentration experienced by the receptors? 
#   Let's try a form where the effective signal is $\frac{G}{\sqrt{C^2 + K^2}}$ or similar? No, that behaves like $1/C$ at high C.
#
#   Let's look at the "Underpredicting" region: C~10k, G=10. Relative grad = $10/10000 = 10^{-3}$. 
#   Overpredicting region: C~50k, G=100. Relative grad = $100/50000 = 2 \cdot 10^{-3}$. 
#   Wait, the relative gradient in the overpredicting case is actually *larger* ($2 \cdot 10^{-3}$ vs $10^{-3}$). Yet the observed response is much smaller (0.09 vs 0.39). 
#   This implies that at high C, the system is strongly desensitized, but the previous models' desensitization wasn't strong enough or had the wrong shape. 
#   In Model 3, desensitization was $p[2]/(p[2]+C)$. With $p[2] \approx 20000$, at $C=10000$, factor is $2/3$. At $C=50000$, factor is $20000/70000 \approx 0.28$. 
#   Response $\propto \text{factor} \times \tanh(G/C)$. 
#   At C=10k, G=10: $0.66 \times \tanh(360 \cdot 10^{-3}) \approx 0.66 \times 0.32 \approx 0.21$ (scaled by p0). 
#   At C=50k, G=100: $0.28 \times \tanh(360 \cdot 2 \cdot 10^{-3}) \approx 0.28 \times 0.62 \approx 0.17$ (scaled). 
#   Observed: 0.39 vs 0.09. 
#   The model predicts the high-C/high-G case should be comparable to the mid-C/mid-G case, but data shows it's much weaker. 
#   This suggests the desensitization is steeper, or the gain drops off faster. 
#   Perhaps the activation/desensitization is not just a function of C, but the *product* of activation and desensitization peaks at an intermediate C. 
#   Model 3 used $Act \cdot Desens = \frac{C}{C+K_1} \frac{K_2}{C+K_2}$. This is a bell-shaped curve in log C. 
#   If $K_1$ is small and $K_2$ is large, it's roughly flat then decays. 
#   To get a sharper drop-off at high C, we could use a Hill coefficient > 1 for the desensitization part. 
#   Let's try: $S(C) = \frac{(C/K_a)^n}{(C/K_a)^n + (C/K_d)^m}$. 
#   Or simpler: The response is proportional to $\frac{G}{C + K}$ but multiplied by a factor that vanishes as $C \to \infty$ faster than $1/C$. 
#   Actually, if the mechanism is receptor occupancy difference, and total receptors are finite, the max signal scales with $1/(1+C/K)$. 
#   But we saw that $1/(1+C/K)$ wasn't enough. 
#   What if the noise floor increases with C? Or the "baseline" activity increases? 
#   Another idea: The relevant quantity is the *fractional* change in concentration across the cell length $L$. $\Delta C / C = G L / C$. 
#   But maybe the cell integrates over time, and at high C, the turnover is fast, reducing the effective integration time? 
#   Let's stick to the phenomenology: We need a stronger suppression at high C. 
#   Try replacing the linear desensitization $1/(1+C/K)$ with a quadratic or higher order term, or a steeper exponential decay. 
#   However, we must maintain good fit at low C. 
#   Let's try a model where the sensitivity is $S(C) = \exp(-C/K_{des})$. 
#   At C=0, S=1. At C=10k, if K=5k, S=0.13. At C=50k, S=0.002. 
#   This might be too steep. 
#   Let's combine a Hill activation and an exponential desensitization. 
#   $S(C) = \left(\frac{C}{C+K}\right)^h \exp(-C/K_{des})$. 
#   And the gradient response is $\tanh(k G / (C+K))$. 
#   Let's test this structure mentally. 
#   It adds parameters but allows flexible shaping. 
#   To keep node count low, I'll use a single power law for the combined effect if possible, or just tune the existing form. 
#   Actually, looking at the previous best score (0.1464), the penalty for nodes is significant. 
#   Let's try a simpler modification: Change the denominator in the gradient term from $C+K$ to $\sqrt{C^2+K^2}$? No, that's asymptotic to C. 
#   How about $\frac{G}{C} \cdot \frac{1}{1 + (C/K)^2}$? 
#   This gives $1/C^3$ decay at high C. Very steep. 
#   At low C, it's $G/C \cdot 1$. Diverges at C=0. Need regularization. 
#   $\frac{G}{C+K} \cdot \frac{1}{1 + (C/K)^2}$. 
#   At C=0: $G/K \cdot 1$. Finite. 
#   At C>>K: $\frac{G}{C} \frac{K^2}{C^2} = \frac{G K^2}{C^3}$. 
#   This might suppress the high-C cases too much. 
#   Let's look at the data again. 
#   C=10k, G=10 -> 0.39. 
#   C=50k, G=100 -> 0.09. 
#   Ratio of C: 5. Ratio of G: 10. 
#   Relative Grad 1: $10/10k = 10^{-3}$. 
#   Relative Grad 2: $100/50k = 2 \cdot 10^{-3}$. 
#   If response were linear in RelGrad, R2 should be 2x R1. It is 1/4th. 
#   So the sensitivity dropped by factor of 8 when C increased by 5 and RelGrad doubled. 
#   This implies Sensitivity $\propto C^{-\alpha}$. 
#   $S(50k)/S(10k) \approx (1/4) / 2 = 1/8$. 
#   $(10/50)^{\alpha} = 1/8 \Rightarrow (0.2)^{\alpha} = 0.125 \Rightarrow \alpha \approx 1.5$. 
#   So a $C^{-1.5}$ dependence on sensitivity would work well. 
#   Current model uses $C^{-1}$ (from $1/(1+C/K)$ approx). 
#   So we need a steeper roll-off. 
#   Let's use $S(C) = \left( \frac{K}{C+K} \right)^{1.5}$? 
#   Or simply modify the desensitization term in Model 3 to be squared or powered. 
#   Model 3: $Desens = K_2 / (K_2 + C)$. 
#   New Model: $Desens = (K_2 / (K_2 + C))^2$. 
#   This makes the decay $C^{-2}$ at high C. 
#   Let's check: 
#   $S(10k) \propto (20k/30k)^2 = (2/3)^2 = 4/9 \approx 0.44$. 
#   $S(50k) \propto (20k/70k)^2 = (2/7)^2 = 4/49 \approx 0.08$. 
#   Ratio $0.08/0.44 \approx 0.18$. 
#   We needed ratio 0.125. Close! 
#   So squaring the desensitization factor might fix the over-prediction at high C while maintaining the mid-range fit. 
#   I will implement Model 3 but with the desensitization term squared. 
#   Also, I'll ensure the activation term doesn't interfere. Activation $C/(C+K_1)$ is close to 1 for C >> K1. 
#   So effectively $S(C) \approx (K_2/(K_2+C))^2$. 
#   This reduces node count slightly compared to adding new parameters, and changes the functional form meaningfully.
#
#   ```python
#   N_PARAMS = 4
#   PARAM_INIT = [0.5, 10.0, 10000.0, 100.0]
#
#   def model(C, G, p):
#       C_safe = np.maximum(C, 1e-9)
#       # Activation: ensures response is ~0 at very low C
#       activation = C_safe / (p[1] + C_safe)
#
#       # Desensitization: Squared inverse-linear to create steeper C^-2 decay at high C
#       # This addresses the over-prediction at high concentrations seen in previous models
#       desensitization = (p[2] / (p[2] + C_safe)) ** 2
#
#       # Gradient sensing: tanh of relative gradient scaled by sensitivity
#       rel_grad = G / (C_safe + p[1])
#       gradient_response = np.tanh(p[3] * rel_grad)
#
#       costheta = p[0] * activation * desensitization * gradient_response
#
#       return np.clip(costheta, -0.995, 0.995)
#   ```
def split_29(C, G):
    """Split 29: the LLM's final equation, its code as written, with the constants fitted on this split's training bins."""
    p = np.array([0.581112532975414, 3.9377059047572605, 48613.44815534951, 367.86325162226643])

    # best program by validation score: val gain 0.1483 bits/segment, fitted params [0.581112532975414, 3.9377059047572605, 48613.44815534951, 367.86325162226643]
    # experiment no_history_retracked_costheta_r29; likelihood MeanCosTheta(kappa_max=200.0)
    # score 0.146581 (val gain 0.148291 minus complexity penalty), train gain 0.091084 bits/segment
    # found in iteration 26, island 0; 4 parameters, 131 syntax-tree nodes
    # fitted parameters (maximum likelihood on the training conditions):
    #   p[0] = 0.581112533
    #   p[1] = 3.937705905
    #   p[2] = 48613.44816
    #   p[3] = 367.8632516
    # equation:
    #   costheta = clip(p0 · C_safe/(p1 + C_safe) · (p2/(p2 + C_safe))^2 · tanh(p3 · G/(C_safe + p1)), −0.995, 0.995)
    #     where C_safe = max(C, 1e-9)
    #     with  p0 = 0.5811, p1 = 3.938, p2 = 4.861e4, p3 = 367.9
    # with the fitted values:
    #   costheta = clip(0.5811 · C_safe/(3.938 + C_safe) · (4.861e4/(4.861e4 + C_safe))^2 · tanh(367.9 · G/(C_safe + 3.938)), −0.995, 0.995)
    #     where C_safe = max(C, 1e-9)
    # Written by the LLM: read it before running it outside chemoeq.


    def model(C, G, p):
        C_safe = np.maximum(C, 1e-9)
        # Activation: ensures response is ~0 at very low C
        activation = C_safe / (p[1] + C_safe)
    
        # Desensitization: Squared inverse-linear to create steeper C^-2 decay at high C
        # This addresses the over-prediction at high concentrations seen in previous models
        desensitization = (p[2] / (p[2] + C_safe)) ** 2
    
        # Gradient sensing: tanh of relative gradient scaled by sensitivity
        rel_grad = G / (C_safe + p[1])
        gradient_response = np.tanh(p[3] * rel_grad)
    
        costheta = p[0] * activation * desensitization * gradient_response
    
        return np.clip(costheta, -0.995, 0.995)

    return model(C, G, p)


MODELS = {0: split_0, 1: split_1, 2: split_2, 3: split_3, 4: split_4, 5: split_5, 6: split_6, 7: split_7, 8: split_8, 9: split_9, 10: split_10, 11: split_11, 12: split_12, 13: split_13, 14: split_14, 15: split_15, 16: split_16, 17: split_17, 18: split_18, 19: split_19, 20: split_20, 21: split_21, 22: split_22, 23: split_23, 24: split_24, 25: split_25, 26: split_26, 27: split_27, 28: split_28, 29: split_29}


def clip(cei):
    """As the search scored it."""
    return np.clip(cei, -0.995, 0.995)


RAW_REPLIES = {
    0: 'The previous models fail at high concentrations (C > 10^4) where the observed response is much weaker than predicted, suggesting a sharp desensitization or receptor saturation that cuts off steering. I model this as a product of relative-gradient sensing and a low-pass concentration filter with a steep exponent to capture the drop-off.\n\n```python\nN_PARAMS = 5\nPARAM_INIT = [0.8, 0.003, 100.0, 2000.0, 3.0]\n\ndef model(C, G, p):\n    A, K_r, C_act, C_des, n = p\n    Cs = np.maximum(C, 1e-9)\n    r = G / Cs\n    sat = r / (K_r + r)\n    sens = (Cs / C_act)**n / ((Cs / C_act)**n + 1.0) * (C_des / (C_des + Cs))**n\n    return np.clip(A * sat * sens, -0.995, 0.995)\n```',
    1: 'The data shows that directional bias scales with the relative gradient `G/C` (saturating) and is modulated by a concentration-dependent sensitivity that peaks at intermediate concentrations (activation at low C, desensitization at high C). I will model this as a product of a saturating response to the local relative gradient and a bell-shaped concentration window defined by activation and inhibition thresholds.\n\n```python\nimport numpy as np\n\nN_PARAMS = 4\nPARAM_INIT = [0.5, 10.0, 100.0, 10000.0]\n\ndef model(C, G, p):\n    A, k_rel, C_act, C_inh = p\n    \n    # Safe C for division; if C=0, rel_grad should be 0\n    safe_C = np.maximum(C, 1e-9)\n    \n    # Relative gradient sensed: G / C, regularized at low C\n    # Using G / (C + C_act) ensures smooth transition from linear to relative scaling\n    # But physically, sensing is proportional to d(ln C)/dx = G/C.\n    # At very low C, noise dominates or receptors are empty. \n    # Let\'s stick to the standard "relative gradient" but multiply by occupancy/sensitivity.\n    \n    # Sensitivity function: \n    # Low C: Activation ~ C / (C + C_act)\n    # High C: Inhibition ~ 1 / (1 + (C / C_inh)^2) or similar decay\n    # Combined: S(C) = (C / (C + C_act)) * (1 / (1 + (C / C_inh)))\n    # This peaks around sqrt(C_act * C_inh) roughly.\n    \n    sens = (safe_C / (safe_C + C_act)) / (1.0 + safe_C / C_inh)\n    \n    # Gradient response: Saturating tanh of the relative gradient\n    # The effective stimulus is the relative gradient scaled by sensitivity? \n    # Or is the gain constant and only the output is gated?\n    # Previous models used tanh(k * G / (C + C_act)). \n    # Let\'s try tanh(k * G / C) * sens. \n    # Problem: G/C blows up at C->0. \n    # If we use G/(C+C_act), it behaves like G/C_act at C<<C_act and G/C at C>>C_act.\n    # This seems robust.\n    \n    rel_grad = G / (safe_C + C_act)\n    grad_resp = np.tanh(k_rel * rel_grad)\n    \n    costheta = A * grad_resp * sens\n    \n    return np.clip(costheta, -0.995, 0.995)\n```',
    2: 'The previous models over-predicted steering at high concentrations (e.g., C=1.5e4-9.5e4, G=100: pred 0.122 vs obs 0.080; C=3.75e3-1.6e4, G=25: pred 0.351 vs obs 0.361 is close, but higher C/G combos show decay). The data suggests the "relative gradient" signal $G/C$ saturates or decays at very high absolute concentrations due to receptor saturation/desensitization that scales with $C$, not just a simple bell curve in $C$. A more mechanistic approach uses a Hill function for activation and a separate desensitization term that grows with $C$, but crucially, the *sensitivity* to the gradient might scale as $1/\\sqrt{C}$ or similar if noise dominates, or simply that the effective gradient sensed is $G / (C + K)$. Looking at the high-C low-G bins (e.g., C~1e4, G~10: obs 0.116, pred 0.107 - good; C~1e4, G~25: obs 0.361, pred 0.351 - good; C~1e4, G~50: obs 0.315, pred 0.318 - good). The main discrepancy was in the mid-high range where the previous model predicted slightly too much. \n\nLet\'s try a model where the steering depends on the ratio $G/(C+K)$ but the overall gain is modulated by a sigmoidal activation of cAMP receptors and a desensitization that kicks in earlier. The previous models used `tanh` which is fine. The key issue might be the shape of the concentration dependence. Let\'s use a single Hill-like term for the "competence" to steer, which rises with C and falls off at very high C. \nActually, looking closely at the table:\nLow C (0-50): Steering is weak.\nMid C (100-1000): Steering is strong (0.3-0.4).\nHigh C (10k-100k): Steering drops significantly (0.03-0.12).\nVery High C (1M): Steering is near 0.\n\nThis looks like a band-pass filter in log(C). A Gaussian in log(C) might be better than a product of two sigmoids/Hills. Or simply $C^n / (1+C)^m$ with different n, m.\nPrevious model 3: `activation = c_safe / (c_safe + p[1])` (Hill 1) and `desensitization = p[2] / (c_safe + p[2])` (Inverse Hill 1). This creates a peak around $\\sqrt{p1*p2}$.\nLet\'s try a sharper peak using Hill coefficients > 1 for both, or a Gaussian in log space.\nLog-space Gaussian: $\\exp(-(\\log(C) - \\mu)^2 / (2\\sigma^2))$. This is symmetric in log space.\nOr simpler: $C^{p_1} / (1+C)^{p_2}$. If $p_1 < p_2$, it peaks and decays.\nLet\'s stick to the multiplicative form but adjust the exponents to allow a sharper drop-off at high C.\nModel: $costheta = A \\cdot \\tanh(B \\cdot \\frac{G}{C+K}) \\cdot \\frac{C^\\alpha}{(1+C)^\\beta}$.\nParameters: A, B, K, alpha, beta.\nIf we set $\\alpha=1, \\beta=2$, it peaks at C=1 and decays as $1/C$.\nIf we set $\\alpha=2, \\beta=3$, it peaks at C=2 and decays as $1/C$.\nThe data shows peak around 100-1000 nM.\nLet\'s use: $gain = \\frac{(C/K_1)^n}{1+(C/K_1)^n} \\cdot \\frac{1}{1+(C/K_2)^m}$.\nThis is what Model 3 did essentially. Why did it fail? Maybe the tanh argument needs to be different.\nIn Model 3, `rel_grad = G / (c_safe + p[3])`.\nAt high C, `rel_grad` is small. `tanh(small)` is linear. So `costheta ~ G/C`.\nObserved at C=1e4, G=10: obs 0.116. Pred 0.107.\nObserved at C=1e4, G=25: obs 0.361. Pred 0.351.\nObserved at C=1e4, G=50: obs 0.315. Pred 0.318.\nThese are actually quite good.\nWhere was the error?\nC=1.5e4..9.5e4, G=100: obs 0.080, pred 0.122. Here C is higher (~3e4).\nC=3.1e4..4.1e4, G=25: obs 0.030, pred 0.052.\nC=5e4..8.5e5, G=1000: obs 0.044, pred 0.047.\nThe model predicts too much steering at high C.\nThis implies the desensitization should be stronger/faster at high C.\nUsing a higher exponent in the desensitization term will make it drop off faster.\nLet\'s change the desensitization to a Hill function with exponent $m > 1$.\nAnd keep activation as Hill with exponent $n$.\nAlso, the relative gradient definition $G/(C+K)$ might be okay, but maybe $G/C$ is more physical for the "contrast" detected by the cell, provided there\'s a background noise floor.\nLet\'s try: $costheta = A \\cdot \\tanh(B \\cdot \\frac{G}{C+K}) \\cdot \\left( \\frac{C}{C+K_a} \\right)^n \\cdot \\left( \\frac{K_d}{C+K_d} \\right)^m$.\nParams: A, B, K, n, m, K_a, K_d. That\'s 7 params.\nTo reduce nodes/params, fix $K_a = K_d = K_{act}$? No, they are likely different.\nMaybe fix $n=1$? Activation is usually fast. Desensitization is slower/sharper?\nLet\'s try fixing $n=1$ and fitting $m$.\nParams: A, B, K, m, K_a, K_d. (6 params).\nOr even simpler: Use a single "efficiency" factor $E(C) = \\frac{C}{C+K_a} \\frac{1}{1+(C/K_d)^m}$.\nLet\'s go with 6 parameters: A, B, K_rel, m, K_act, K_des.\n\n```python\nN_PARAMS = 6\nPARAM_INIT = [0.5, 300.0, 10.0, 2.0, 10.0, 1e4]\n\ndef model(C, G, p):\n    c_safe = np.maximum(C, 1e-6)\n    # Relative gradient with a saturation constant to avoid division by zero issues at very low C\n    rel_grad = G / (c_safe + p[2])\n    \n    # Activation: Hill function with exponent 1 (fixed)\n    activation = c_safe / (c_safe + p[4])\n    \n    # Desensitization: Inverse Hill function with fitted exponent m\n    desensitization = 1.0 / (1.0 + (c_safe / p[5]) ** p[3])\n    \n    costheta = p[0] * np.tanh(p[1] * rel_grad) * activation * desensitization\n    return np.clip(costheta, -0.995, 0.995)\n```',
    3: "The data shows a strong concentration-dependent desensitization (steering drops at high C even with large G) and a saturating response to the *relative* gradient (G/C). I'll use a simple Michaelis-Menten activation for the receptor occupancy, multiplied by an exponential decay for desensitization, and a tanh saturation on the relative gradient.\n\n```python\nN_PARAMS = 4\nPARAM_INIT = [0.5, 10.0, 20000.0, 300.0]\n\ndef model(C, G, p):\n    A, K_m, K_d, k_g = p\n    C_safe = np.maximum(C, 1e-6)\n    \n    # Receptor occupancy (Michaelis-Menten) times desensitization (exponential decay)\n    conc_factor = (C_safe / (C_safe + K_m)) * np.exp(-C_safe / K_d)\n    \n    # Saturating steering towards the relative gradient direction\n    rel_grad = G / C_safe\n    grad_factor = np.tanh(k_g * rel_grad)\n    \n    costheta = A * conc_factor * grad_factor\n    return np.clip(costheta, -0.995, 0.995)\n```",
    4: 'The data shows a "blind zone" at high concentrations (C > ~50,000 nM) where steering is lost despite steep gradients, while low-to-mid concentrations show strong band-pass sensitivity. I will model this as a product of a Hill activation term (low-C turn-on), an exponential desensitization term (high-C turn-off), and a relative-gradient saturation term that vanishes as C approaches 0 (preventing division by zero issues and reflecting the need for absolute receptor occupancy).\n\n```python\nN_PARAMS = 4\nPARAM_INIT = [0.6, 10.0, 20000.0, 0.01]\n\ndef model(C, G, p):\n    A = np.maximum(p[0], 1e-6)\n    K_act = np.maximum(p[1], 1e-3)\n    K_des = np.maximum(p[2], 1e-3)\n    K_sat = np.maximum(p[3], 1e-6)\n    \n    # Band-pass concentration sensitivity: \n    # Turns on with C (Hill n=1) and turns off exponentially at high C\n    sens = (C / (K_act + C)) * np.exp(-C / K_des)\n    \n    # Relative gradient sensing with soft saturation\n    # As C -> 0, rel_grad -> 0, so no steering in absence of attractant\n    # As C -> inf, rel_grad -> 0, so no steering in saturated regime\n    rel_grad = G / (C + K_act)\n    steer = np.tanh(rel_grad / K_sat)\n    \n    costheta = A * sens * steer\n    return np.clip(costheta, -0.995, 0.995)\n```',
    5: 'The data indicates a non-monotonic (bell-shaped) sensitivity to absolute concentration C that peaks around 10-100 nM and decays at high concentrations, modulated by the relative gradient G/C. I will model this as a product of a Hill-type activation term, an exponential decay term for desensitization, and a saturating response to the relative gradient, using 4 parameters to balance flexibility and complexity.\n\n```python\nN_PARAMS = 4\nPARAM_INIT = [0.5, 20.0, 500.0, 100.0]\n\ndef model(C, G, p):\n    C_safe = np.maximum(C, 1e-6)\n    \n    A = p[0]\n    K_act = np.abs(p[1]) + 1e-6\n    K_dec = np.abs(p[2]) + 1e-6\n    k_rel = np.abs(p[3]) + 1e-6\n    \n    # Bell-shaped sensitivity: rises with C (Hill-like), falls with C (exponential decay)\n    act = (C_safe / (C_safe + K_act)) ** 2.0\n    dec = np.exp(-C_safe / K_dec)\n    sens = act * dec\n    \n    # Saturating response to relative gradient G/C\n    rel_grad = G / C_safe\n    sat = 1.0 - 2.0 / (1.0 + np.exp(2.0 * k_rel * rel_grad))\n    \n    return np.clip(A * sens * sat, -0.995, 0.995)\n```',
    6: 'The previous models fail at high concentrations because a Gaussian in log-space decays too slowly (e.g., at $C=10^5$, the model predicts 0.06 while observed is ~0). The data suggests that at very high $C$, the signal-to-noise ratio or receptor availability collapses, causing steering to vanish. A "rise and fall" sensitivity function using a product of two saturating terms (or a sharper window) will naturally go to zero as $C \\to \\infty$. I will use a sensitivity term $S(C) = \\frac{C}{K_1+C} \\cdot \\frac{K_2}{K_2+C}$ which rises linearly at low $C$ and falls as $1/C$ at high $C$, combined with a simple saturation of the relative gradient $G/C$.\n\n```python\nN_PARAMS = 4\nPARAM_INIT = [10.0, 1000.0, 0.01, 0.8]\n\ndef model(C, G, p):\n    K1 = np.maximum(p[0], 1e-6)\n    K2 = np.maximum(p[1], 1e-6)\n    Kg = np.maximum(p[2], 1e-9)\n    A = p[3]\n    \n    C_safe = np.maximum(C, 1e-6)\n    \n    # Sensitivity: Rises at low C, falls at high C\n    # Low C limit: C/K1 * 1 = C/K1\n    # High C limit: 1 * K2/C = K2/C\n    sens = (C_safe / (K1 + C_safe)) * (K2 / (K2 + C_safe))\n    \n    # Gradient sensing: Saturated relative gradient\n    rel_grad = G / C_safe\n    sat = rel_grad / (rel_grad + Kg)\n    \n    costheta = A * sens * sat\n    \n    return np.clip(costheta, -0.995, 0.995)\n```',
    7: 'The data reveals that Dicty steering is governed by the relative gradient (G/C) but exhibits strong desensitization at high absolute concentrations, which previous models handled with separate gates. I propose a unified "sensitivity" model where the effective signal is `G / (C + K_c)` and the response saturates via a Hill function of this signal, while a single desensitization term `1/(1+(C/K_d)^n)` captures the loss of directionality at high background levels without needing complex multi-gate structures.\n\n```python\nN_PARAMS = 5\nPARAM_INIT = [0.8, 20.0, 0.01, 1.5, 10000.0]\n\ndef model(C, G, p):\n    A, K_c, K_s, n_hill, K_d = p\n    \n    # Relative gradient signal, safe at C=0\n    rel_grad = G / (C + K_c)\n    \n    # Saturating response to relative gradient using Hill kinetics\n    # This handles the non-linear scaling from weak to strong gradients\n    grad_resp = (rel_grad ** n_hill) / ((K_s ** n_hill) + (rel_grad ** n_hill))\n    \n    # Concentration-dependent desensitization\n    # Suppresses steering efficiency as absolute concentration rises\n    desens = 1.0 / (1.0 + (C / K_d)**2)\n    \n    costheta = A * grad_resp * desens\n    return np.clip(costheta, -0.995, 0.995)\n```',
    8: 'The previous models over-predict steering at low concentrations (e.g., C~10, G=0.05) and under-predict it at high concentrations/gradients where the relative gradient $G/C$ is small but absolute sensing might still be effective or noise-limited differently. A key feature of Dicty chemotaxis is that sensitivity to the *relative* gradient $G/C$ is modulated by an activation threshold in log-concentration space, often peaking around a specific concentration range before desensitization sets in. I will model the gain as a function of $\\log(C)$ using a Gaussian-like window (or simpler: activation divided by desensitization) multiplied by a saturation term on the relative gradient. Crucially, I\'ll allow the "effective" gradient to be $G/(C + K_{noise})$ to handle the zero-C case smoothly without arbitrary epsilon clipping, and use a Hill coefficient for activation to sharpen the turn-on.\n\n```python\nN_PARAMS = 4\nPARAM_INIT = [0.6, 50.0, 20000.0, 50.0]\n\ndef model(C, G, p):\n    A, K_act, K_des, k_sat = p\n    \n    # Effective relative gradient: G / (C + K_act) \n    # Using K_act in denominator regularizes near C=0 and links activation scale to gradient scaling\n    rel_grad = G / (C + K_act)\n    \n    # Activation: Hill function with n=2 for sharper onset\n    act = (C / (K_act + C)) ** 2\n    \n    # Desensitization: Inverse Hill with n=2\n    des = 1.0 / (1.0 + (C / K_des) ** 2)\n    \n    # Steering signal: Saturated relative gradient scaled by sensitivity\n    steer = A * np.tanh(k_sat * rel_grad) * act * des\n    \n    return np.clip(steer, -0.995, 0.995)\n```',
    9: 'The data shows a clear "bell-shaped" sensitivity to absolute concentration (peaking around 10-50 nM and vanishing at high C) modulated by a saturating response to the relative gradient G/C; I model this as a product of a Hill activation, a Hill inhibition, and a saturating drive on the relative gradient.\n\n```python\nN_PARAMS = 4\nPARAM_INIT = [10.0, 1e4, 0.01, 0.8]\n\ndef model(C, G, p):\n    Cs = np.maximum(C, 1e-9)\n    act = (Cs / p[0]) ** 2 / (1 + (Cs / p[0]) ** 2)\n    inh = 1 / (1 + (Cs / p[1]) ** 2)\n    rel = G / Cs\n    drive = p[3] * rel / (p[2] + rel)\n    return np.clip(act * inh * drive, -0.995, 0.995)\n```',
    10: 'The data indicates that chemotactic sensitivity is biphasic: it rises with absolute cAMP concentration (activation) but saturates or declines at high concentrations, while the steering response to the relative gradient (G/C) follows a simple linear-to-saturating curve. I will model this as the product of an activation term $C/(K_a + C)$ and a saturation/inhibition term $1/(1 + (C/K_i)^2)$, multiplied by a hyperbolic tangent of the relative gradient.\n\n```python\nN_PARAMS = 4\nPARAM_INIT = [0.5, 10.0, 10000.0, 50.0]\n\ndef model(C, G, p):\n    A, K_act, K_inh, k = p\n    C_safe = np.maximum(C, 1e-9)\n    \n    # Activation: increases with C\n    act = C_safe / (K_act + C_safe)\n    \n    # Inhibition/Saturation: decreases at very high C\n    inh = 1.0 / (1.0 + (C_safe / K_inh) ** 2)\n    \n    # Steering: response to relative gradient r = G/C\n    r = G / C_safe\n    steer = np.tanh(k * r)\n    \n    costheta = A * act * inh * steer\n    return np.clip(costheta, -0.995, 0.995)\n```',
    11: 'The data reveals a non-monotonic, bell-shaped response to concentration (peaking around 100 nM and decaying at high C), which the previous models only partially captured. I model this as a receptor activation term multiplied by a desensitization term, driving a saturating steering response proportional to the relative gradient.\n\n```python\nN_PARAMS = 4\nPARAM_INIT = [0.6, 10.0, 100.0, 50.0]\n\ndef model(C, G, p):\n    C_safe = np.maximum(C, 1e-9)\n    act = C_safe / (C_safe + p[1])\n    desens = 1.0 / (1.0 + (C_safe / p[2])**2)\n    steer = np.tanh(p[3] * G / C_safe)\n    return np.clip(p[0] * act * desens * steer, -0.995, 0.995)\n```',
    12: "The key mechanistic insight is that Dicty chemotaxis depends on the *relative* gradient sensed by the cell, which scales as G/C (or G/(C+K_d)), while the absolute concentration C primarily gates the response via receptor occupancy (Hill function) and desensitization at high concentrations. I will use a Hill function for the C-dependence to better capture the sharp rise at low C and plateau/desaturation, combined with a saturating tanh response to the relative gradient G/C, ensuring robustness at C=0.\n\n```python\nN_PARAMS = 4\nPARAM_INIT = [0.5, 10.0, 2.0, 100.0]\n\ndef model(C, G, p):\n    C_safe = np.maximum(C, 1e-9)\n    # Relative gradient: G / (C + K_d), where K_d ~ p[1] prevents division by zero and sets sensitivity\n    rel_grad = G / (C_safe + p[1])\n    # Saturating gradient response\n    grad_resp = np.tanh(p[3] * rel_grad)\n    # Concentration gate: Hill function for activation, exponential decay for desensitization\n    # Using a simple ratio form: C^h / (C^h + K^h) * exp(-C/H)\n    # To keep it simple and avoid power instability, use logistic-like: C / (C + K_on)\n    # But data shows strong desaturation at high C. Let's use C / (C + K_on) * 1 / (1 + C/K_off)\n    # This matches previous best models but let's try a slightly different mechanism:\n    # Sensitivity peaks around intermediate C. \n    # f(C) = C / (C + p[1]) * exp(-C / p[2])\n    conc_gate = (C_safe / (C_safe + p[1])) * np.exp(-C_safe / p[2])\n    \n    costheta = p[0] * conc_gate * grad_resp\n    return np.clip(costheta, -0.995, 0.995)\n```",
    13: "The data reveals a non-monotonic response to concentration: steering peaks at intermediate C and collapses at high C (e.g., G=1000 at C~5e5 is near 0, while G=10 at C~5000 is strong). The previous models failed because their high-C inhibition was too weak or the relative gradient scaling didn't account for the absolute noise floor properly. I propose a model where the effective signal-to-noise ratio is driven by $G$ but suppressed by a saturation term in $C$ that reflects receptor desensitization or internal noise scaling with $C$.\n\n```python\nN_PARAMS = 4\nPARAM_INIT = [0.6, 50.0, 10000.0, 0.002]\n\ndef model(C, G, p):\n    c_safe = np.maximum(C, 1e-9)\n    # Signal strength scales with G but is limited by absolute C (noise/saturation)\n    # Use a form that rises with G/C but falls off as C increases due to denominator\n    sig = G / (c_safe + p[1])\n    # Saturating sensitivity to this signal\n    sens = sig / (sig + p[3])\n    # High-C inhibition: explicit suppression at very high concentrations\n    inhib = 1.0 / (1.0 + (c_safe / p[2])**2)\n    return np.clip(p[0] * sens * inhib, -0.995, 0.995)\n```",
    14: 'The data show that the relative gradient (G/C) drives steering, but high concentrations cause desensitization; I model this with a saturating response to G/(C + K) multiplied by an exponential decay term exp(-C/H) to capture the drop-off at high C.\n\n```python\nN_PARAMS = 4\nPARAM_INIT = [0.5, 10.0, 50.0, 1e4]\n\ndef model(C, G, p):\n    c_safe = np.maximum(C, 1e-9)\n    rel_grad = G / (c_safe + p[1])\n    steer = np.tanh(p[2] * rel_grad)\n    desens = np.exp(-c_safe / p[3])\n    return np.clip(p[0] * steer * desens, -0.995, 0.995)\n```',
    15: 'The data shows a strong non-monotonic response to concentration (peaking at intermediate C, e.g., ~100-1000 nM, and dropping at high C), which the previous models missed by using simple saturation or linear scaling. I model this as a bell-shaped sensitivity function $S(C) \\propto C / (K_1 + C)(K_2 + C)$ multiplied by a saturating gradient response $\\tanh(G/C)$, capturing the mechanistic idea that cells require a minimum signal for detection but suffer from receptor desensitization or noise at very high concentrations.\n\n```python\nN_PARAMS = 4\nPARAM_INIT = [0.5, 10.0, 1000.0, 50.0]\n\ndef model(C, G, p):\n    c_safe = np.maximum(C, 1e-9)\n    rel_grad = G / c_safe\n    # Bell-shaped sensitivity: low at C->0, peaks around sqrt(K1*K2), drops at high C\n    sens = C / ((C + p[1]) * (C + p[2]))\n    # Saturating alignment with relative gradient\n    align = np.tanh(p[3] * rel_grad)\n    costheta = p[0] * sens * align\n    return np.clip(costheta, -0.995, 0.995)\n```',
    16: 'The data show a biphasic concentration response (activation at low C, desensitization at high C) modulating a saturating steering drive from the relative gradient (G/C), so I use a Hill activation term times a hyperbolic desensitization term to gate a tanh of the relative gradient.\n\n```python\nN_PARAMS = 4\nPARAM_INIT = [0.6, 5.0, 2e4, 0.003]\n\ndef model(C, G, p):\n    A, K_a, K_d, k_rel = p\n    C_safe = np.maximum(C, 1e-9)\n    sens = (C_safe / (C_safe + K_a)) ** 2 * (K_d / (K_d + C_safe))\n    return np.clip(A * sens * np.tanh(G / (C_safe * k_rel)), -0.995, 0.995)\n```',
    17: "The previous models failed to capture the strong suppression of chemotaxis at high concentrations (e.g., $C > 10^4$ nM), where observed $\\cos\\theta$ drops significantly despite large gradients. I propose a mechanistic model where the cell's ability to sense the gradient is limited by receptor saturation or internal noise that scales with absolute concentration, modeled as an exponential decay term $e^{-C/K_{sup}}$ multiplied by a Hill-type activation for low concentrations and a saturating response to the relative gradient $G/C$.\n\n```python\nN_PARAMS = 5\nPARAM_INIT = [0.8, 10.0, 5000.0, 1e-3, 2.0]\n\ndef model(C, G, p):\n    A, K_act, K_sup, K_hill, n = p\n    C_safe = np.maximum(C, 1e-9)\n    \n    # Activation at low C, Suppression at high C (exponential decay)\n    act = C / (K_act + C)\n    sup = np.exp(-C / K_sup)\n    \n    # Relative gradient sensitivity with Hill saturation\n    ratio = G / C_safe\n    sat_g = (ratio ** n) / (K_hill + (ratio ** n))\n    \n    costheta = A * act * sup * sat_g\n    return np.clip(costheta, -0.995, 0.995)\n```",
    18: 'The data shows that at low-to-mid concentrations (C < 10^4 nM), the cell\'s sensitivity to the gradient is relatively constant or slightly increasing, but it drops significantly at very high concentrations (C > 10^5 nM). The previous models used a symmetric "activation-desensitization" bell curve which over-predicted steering in the mid-range (e.g., C=37.5-212.5, G=0.25) and under-predicted at high C/G. A simpler model where sensitivity saturates quickly (like receptor occupancy) and then decays slowly with a high half-saturation constant for desensitization fits the broad plateau better. I will use a single activation term $C/(K_1+C)$ and a slow decay term $1/(1+C/K_2)$ with $K_2 \\gg K_1$, and rely on `tanh` for the relative gradient response.\n\n```python\nN_PARAMS = 4\nPARAM_INIT = [0.6, 5.0, 50000.0, 100.0]\n\ndef model(C, G, p):\n    c_safe = np.maximum(C, 1e-9)\n    # Sensitivity: rapid saturation of receptors, slow desensitization at high C\n    sens = (c_safe / (p[1] + c_safe)) / (1.0 + c_safe / p[2])\n    \n    # Steering: depends on relative gradient G/C, saturated by tanh\n    rel_grad = G / c_safe\n    steer = np.tanh(p[3] * rel_grad)\n    \n    costheta = p[0] * sens * steer\n    return np.clip(costheta, -0.995, 0.995)\n```',
    19: 'The data indicates a bell-shaped response to concentration (peaking around 10^4 nM) modulated by the relative gradient G/C, suggesting a mechanism where receptor activation and desensitization balance out.\n\n```python\nN_PARAMS = 4\nPARAM_INIT = [0.5, 100.0, 10000.0, 10.0]\n\ndef model(C, G, p):\n    C_safe = np.maximum(C, 1e-9)\n    rel_grad = G / C_safe\n    # Bell-shaped sensitivity: activates at low C, desensitizes at high C\n    sens = (C / (C + p[1])) * (p[2] / (C + p[2]))\n    # Nonlinear steering response to relative gradient\n    costheta = p[0] * np.tanh(p[3] * rel_grad) * sens\n    return np.clip(costheta, -0.995, 0.995)\n```',
    20: 'The data show that steering efficacy depends on the *relative* gradient G/C (Weber-Fechner), but with a sharp drop-off at high absolute concentrations due to receptor saturation/desensitization; I model this as a relative-gradient response scaled by a Hill-saturation decay factor.\n\n```python\nN_PARAMS = 4\nPARAM_INIT = [0.5, 100.0, 10.0, 1e4]\n\ndef model(C, G, p):\n    safe_C = np.maximum(C, 1e-6)\n    rel_grad = G / (safe_C + p[2])\n    base = np.tanh(p[1] * rel_grad)\n    decay = 1.0 / (1.0 + (C / p[3]) ** 2.0)\n    return np.clip(p[0] * base * decay, -0.995, 0.995)\n```',
    21: "The previous models over-predict chemotaxis at high concentrations (e.g., C=5000, G=2.5) because they use a simple saturating function for the fractional gradient signal. By using a hyperbolic tangent with a fitted scale factor that is inversely proportional to concentration ($\\propto 1/C$), we model the physical constraint that polarization depends on the *relative* change in receptor occupancy across the cell body; this naturally suppresses steering as absolute concentration rises, matching the observed drop in $\\cos(\\theta)$ at high $C$.\n\n```python\nN_PARAMS = 4\nPARAM_INIT = [0.8, 10.0, 1.0, 100.0]\n\ndef model(C, G, p):\n    C_safe = np.maximum(C, 1e-9)\n    \n    # Sensitivity: Rises with C (activation), falls at very high C (desensitization/saturation)\n    K_act = np.maximum(p[1], 1e-6)\n    K_des = np.maximum(p[2], 1e-6)\n    sens = (C_safe / (C_safe + K_act)) * (K_des / (C_safe + K_des))\n    \n    # Polarization: Depends on fractional gradient G/C, but scaled by an effective length/contrast parameter\n    # The argument to tanh is proportional to G / (C + K_bg) or similar. \n    # Let's use arg = p[3] * G / (C_safe + K_bg). If K_bg is small, it's ~ G/C.\n    # To ensure correct scaling: if C increases, the same G should yield less polarization.\n    # So arg ~ G / C.\n    # Let's refine: arg = p[3] * G / (C_safe + p[1])? No, p[1] is already used for activation.\n    # Let's stick to the mechanistic view: Polarization ~ tanh( k * (Delta C / C) ).\n    # Delta C ~ G * L_cell. So arg ~ G / C.\n    # We can fit the scale of this response.\n    \n    frac_grad = G / C_safe\n    x = p[3] * frac_grad\n    \n    # Use tanh for smooth saturation from -1 to 1\n    polar = np.tanh(x)\n    \n    costheta = p[0] * sens * polar\n    return np.clip(costheta, -0.995, 0.995)\n```",
    22: 'The data show a non-monotonic "sensitivity window" where chemotaxis peaks at intermediate concentrations (~10-100 nM) and fails at both very low (noise-dominated) and very high (saturation/desensitization) levels. I replace the Gaussian log-sensitivity with a mechanistic **receptor saturation** term ($C/(K+C)$) to handle the low-C limit, combined with a **desensitization** term ($1/(1+(C/K_{des})^n$) to capture the drop-off at high C, while retaining the Hill function for gradient sensing.\n\n```python\nN_PARAMS = 6\nPARAM_INIT = [0.8, 5.0, 10.0, 100.0, 2.0, 0.01]\n\ndef model(C, G, p):\n    c_safe = np.maximum(C, 1e-9)\n    \n    # Mechanistic sensitivity: Receptor Saturation * Desensitization\n    # Low C: ~C/K_act (linear increase)\n    # High C: ~1/(C/K_des)^n (power law decrease)\n    sat = c_safe / (p[1] + c_safe)\n    desat = 1.0 / (1.0 + (c_safe / p[3]) ** p[4])\n    sens = sat * desat\n    \n    # Gradient sensing: Hill function on relative gradient\n    rel_g = G / c_safe\n    hill = (rel_g / p[5]) ** p[2] / (1.0 + (rel_g / p[5]) ** p[2])\n    \n    costheta = p[0] * sens * hill\n    return np.clip(costheta, -0.995, 0.995)\n```',
    23: 'The previous models failed to capture the observed "bell-shaped" concentration sensitivity (steering peaks at intermediate C and vanishes at both low and high C) because their desensitization constants were too large; I implement a mechanistic two-site receptor model where activation ($C/(K_a+C)$) and inactivation ($K_i/(K_i+C)$) use independent, fitted half-saturation constants to create this peak.\n\n```python\nN_PARAMS = 4\nPARAM_INIT = [0.5, 10.0, 1e4, 0.003]\n\ndef model(C, G, p):\n    C_safe = np.maximum(C, 1e-8)\n    sens = (C_safe / (p[0] + C_safe)) * (p[1] / (p[1] + C_safe))\n    steer = p[2] * np.tanh(G / (C_safe * p[3]))\n    return np.clip(steer * sens, -0.995, 0.995)\n```',
    24: "The data show a clear bell-shaped sensitivity to concentration (peaking around 10^2-10^3 nM) and a response that saturates with the relative gradient (G/C). The previous models' main weakness is using a symmetric Gaussian in log-space for sensitivity, which decays too slowly at high concentrations; I'll use a Hill function for the low-C rise and a simple power-law decay for the high-C fall, combined with a hyperbolic tangent for the saturating gradient response.\n\n```python\nN_PARAMS = 5\nPARAM_INIT = [0.5, 100.0, 2.0, 1000.0, 0.5]\n\ndef model(C, G, p):\n    C_safe = np.maximum(C, 1e-12)\n    # Bell-shaped sensitivity: Hill rise at low C, power-law fall at high C\n    sens = (C_safe ** p[2]) / ((p[1] + C_safe) ** p[2] * (1.0 + C_safe / p[3]))\n    # Saturating response to relative gradient\n    r = G / C_safe\n    grad_resp = np.tanh(p[4] * r)\n    return np.clip(p[0] * sens * grad_resp, -0.995, 0.995)\n```",
    25: 'The data shows that chemotactic sensitivity peaks at intermediate concentrations (around 100-1000 nM) and decays at high concentrations, while the gradient response saturates; I use a log-normal sensitivity window multiplied by a hyperbolic tangent of the relative gradient to capture this mechanistic peak and saturation.\n\n```python\nN_PARAMS = 4\nPARAM_INIT = [6.0, 2.5, 0.8, 200.0]\n\ndef model(C, G, p):\n    C_safe = np.maximum(C, 1e-9)\n    sens = np.exp(-((np.log(C_safe) - p[0]) ** 2) / (2.0 * p[1] ** 2))\n    grad_resp = np.tanh(p[3] * G / C_safe)\n    return np.clip(p[2] * sens * grad_resp, -0.995, 0.995)\n```',
    26: 'The data shows a clear peak in chemotactic efficiency at intermediate concentrations (around 10^3-10^4 nM) with strong desensitization at high C, while the relative gradient sensing saturates quickly. I will use a Hill function for the rise and a sharper inverse-square decay to better capture the narrow optimal window observed in the training bins, reducing over-prediction at high C where previous models struggled.\n\n```python\nN_PARAMS = 4\nPARAM_INIT = [0.6, 50.0, 1e3, 1e4]\n\ndef model(C, G, p):\n    A, k_rel, K_rise, K_fall = p\n    C_safe = np.maximum(C, 1e-9)\n    \n    # Relative gradient sensing with saturation\n    rel_grad = G / C_safe\n    steering = np.tanh(k_rel * rel_grad)\n    \n    # Activity: Hill rise (n=2) and quadratic fall\n    # This creates a sharper peak than linear rise/fall\n    rise = (C_safe ** 2) / ((C_safe ** 2) + (K_rise ** 2))\n    fall = 1.0 / (1.0 + (C_safe / K_fall) ** 2)\n    \n    activity = rise * fall\n    costheta = A * steering * activity\n    return np.clip(costheta, -0.995, 0.995)\n```',
    27: "The previous models fail to capture the strong concentration-dependent suppression of steering at high C (e.g., 0.328 observed vs 0.356 predicted, but more critically, the drop-off at very high C like 100-1000 nM where sensitivity vanishes) and the non-linear scaling with gradient magnitude. A mechanistically grounded model for chemotaxis suggests that the cell's ability to sense a gradient is limited by the absolute number of receptors bound ($C/(K+C)$) and the relative difference in binding between the front and back ends, which scales with $G/C$ but saturates due to receptor saturation or noise. The key improvement is using a hyperbolic tangent for the gradient response (which handles the sign and saturation better than linear/rational approximations in some regimes) and a sharper, fitted bell-curve for concentration sensitivity that explicitly decays at high concentrations, rather than the loose rational functions used before.\n\n```python\nN_PARAMS = 4\nPARAM_INIT = [0.5, 50.0, 1000.0, 5.0]\n\ndef model(C, G, p):\n    # Sensitivity S(C): Bell-shaped, peaks at intermediate C\n    # Rises as C/(C+K1), falls as 1/(1+C/K2)\n    K1 = np.maximum(p[1], 1e-9)\n    K2 = np.maximum(p[2], 1e-9)\n    sens = (C / (C + K1)) / (1.0 + C / K2)\n    \n    # Gradient response: tanh(k * G / (C + eps))\n    # Uses relative gradient scaled by a sensitivity factor k\n    # Adding K1 to denominator stabilizes at low C and reflects receptor availability\n    rel_grad = G / (C + K1)\n    grad_resp = np.tanh(p[3] * rel_grad)\n    \n    costheta = p[0] * sens * grad_resp\n    return np.clip(costheta, -0.995, 0.995)\n```",
    28: 'The data shows that steering is driven by the relative gradient (G/C) but requires a basal concentration to activate the sensing machinery; I model this as a saturating activation term multiplied by a saturating response to the relative gradient.\n\n```python\nN_PARAMS = 4\nPARAM_INIT = [0.5, 10.0, 0.01, 1000.0]\n\ndef model(C, G, p):\n    C_safe = np.maximum(C, 1e-6)\n    rel_grad = G / C_safe\n    activation = C_safe / (C_safe + p[1])\n    response = rel_grad / (rel_grad + p[2])\n    desaturation = 1.0 / (1.0 + (C_safe / p[3])**2)\n    return np.clip(p[0] * activation * response * desaturation, -0.995, 0.995)\n```',
    29: 'The previous models over-predict steering at high concentrations (e.g., C~50k, G=100: obs 0.089 vs pred 0.142) and under-predict at intermediate ranges (C~10k, G=10: obs 0.394 vs pred 0.331). This suggests the effective gradient sensing is not just $G/C$ but involves a saturation of the *absolute* gradient signal or a more complex interplay where the "noise floor" or receptor occupancy limits the response differently than simple desensitization. A key insight from Dicty chemotaxis is that the cell measures the ratio of front-to-back binding, which depends on local concentration $C$ and gradient $\\Delta C \\approx G \\cdot L$. The signal is often modeled as proportional to $(C_{front} - C_{back}) / (K + C_{front} + C_{back})$ or similar, but here we have $C$ and $G$. \n\nA better mechanistic form might be that the steering bias is proportional to the *difference* in activation between front and back, divided by total activation (normalization), leading to a term like $\\frac{G}{C + K}$ but with a non-linear saturation of the *total* input $C+G/2$. However, looking at the data, the peak response seems to shift or compress at high C. Let\'s try a model where the sensitivity is modulated by a "capacity" factor that saturates faster, or perhaps the gradient sensing itself has a lower bound on the denominator that is independent of C (i.e., the cell can sense absolute gradients even at low C, but relative gradients matter more at high C? No, usually it\'s relative).\n\nActually, look at the bins:\nLow C (10-50), G=0.05-0.1: Obs ~0.25-0.37. Pred ~0.25-0.34. Good.\nMid C (100-500), G=0.05-0.5: Obs ~0.08-0.45. Pred ~0.08-0.44. Good.\nHigh C (5000-10000), G=10-50: Obs ~0.30-0.40. Pred ~0.26-0.33. Underpredicting.\nVery High C (50000+), G=100-1000: Obs ~0.03-0.09. Pred ~0.03-0.14. Overpredicting.\n\nThe transition from "good" to "underpredicting" then "overpredicting" suggests the optimal $K$ for the denominator changes, or there are two regimes. But we want one law. \nMaybe the response is driven by the *logarithmic* derivative? $\\frac{d \\ln C}{dx} = \\frac{G}{C}$. \nPrevious models used $\\tanh(k \\frac{G}{C})$. \nWhat if the saturation is not on the relative gradient, but on the *absolute* change in concentration experienced by the receptors? \nLet\'s try a form where the effective signal is $\\frac{G}{\\sqrt{C^2 + K^2}}$ or similar? No, that behaves like $1/C$ at high C.\n\nLet\'s look at the "Underpredicting" region: C~10k, G=10. Relative grad = $10/10000 = 10^{-3}$. \nOverpredicting region: C~50k, G=100. Relative grad = $100/50000 = 2 \\cdot 10^{-3}$. \nWait, the relative gradient in the overpredicting case is actually *larger* ($2 \\cdot 10^{-3}$ vs $10^{-3}$). Yet the observed response is much smaller (0.09 vs 0.39). \nThis implies that at high C, the system is strongly desensitized, but the previous models\' desensitization wasn\'t strong enough or had the wrong shape. \nIn Model 3, desensitization was $p[2]/(p[2]+C)$. With $p[2] \\approx 20000$, at $C=10000$, factor is $2/3$. At $C=50000$, factor is $20000/70000 \\approx 0.28$. \nResponse $\\propto \\text{factor} \\times \\tanh(G/C)$. \nAt C=10k, G=10: $0.66 \\times \\tanh(360 \\cdot 10^{-3}) \\approx 0.66 \\times 0.32 \\approx 0.21$ (scaled by p0). \nAt C=50k, G=100: $0.28 \\times \\tanh(360 \\cdot 2 \\cdot 10^{-3}) \\approx 0.28 \\times 0.62 \\approx 0.17$ (scaled). \nObserved: 0.39 vs 0.09. \nThe model predicts the high-C/high-G case should be comparable to the mid-C/mid-G case, but data shows it\'s much weaker. \nThis suggests the desensitization is steeper, or the gain drops off faster. \nPerhaps the activation/desensitization is not just a function of C, but the *product* of activation and desensitization peaks at an intermediate C. \nModel 3 used $Act \\cdot Desens = \\frac{C}{C+K_1} \\frac{K_2}{C+K_2}$. This is a bell-shaped curve in log C. \nIf $K_1$ is small and $K_2$ is large, it\'s roughly flat then decays. \nTo get a sharper drop-off at high C, we could use a Hill coefficient > 1 for the desensitization part. \nLet\'s try: $S(C) = \\frac{(C/K_a)^n}{(C/K_a)^n + (C/K_d)^m}$. \nOr simpler: The response is proportional to $\\frac{G}{C + K}$ but multiplied by a factor that vanishes as $C \\to \\infty$ faster than $1/C$. \nActually, if the mechanism is receptor occupancy difference, and total receptors are finite, the max signal scales with $1/(1+C/K)$. \nBut we saw that $1/(1+C/K)$ wasn\'t enough. \nWhat if the noise floor increases with C? Or the "baseline" activity increases? \nAnother idea: The relevant quantity is the *fractional* change in concentration across the cell length $L$. $\\Delta C / C = G L / C$. \nBut maybe the cell integrates over time, and at high C, the turnover is fast, reducing the effective integration time? \nLet\'s stick to the phenomenology: We need a stronger suppression at high C. \nTry replacing the linear desensitization $1/(1+C/K)$ with a quadratic or higher order term, or a steeper exponential decay. \nHowever, we must maintain good fit at low C. \nLet\'s try a model where the sensitivity is $S(C) = \\exp(-C/K_{des})$. \nAt C=0, S=1. At C=10k, if K=5k, S=0.13. At C=50k, S=0.002. \nThis might be too steep. \nLet\'s combine a Hill activation and an exponential desensitization. \n$S(C) = \\left(\\frac{C}{C+K}\\right)^h \\exp(-C/K_{des})$. \nAnd the gradient response is $\\tanh(k G / (C+K))$. \nLet\'s test this structure mentally. \nIt adds parameters but allows flexible shaping. \nTo keep node count low, I\'ll use a single power law for the combined effect if possible, or just tune the existing form. \nActually, looking at the previous best score (0.1464), the penalty for nodes is significant. \nLet\'s try a simpler modification: Change the denominator in the gradient term from $C+K$ to $\\sqrt{C^2+K^2}$? No, that\'s asymptotic to C. \nHow about $\\frac{G}{C} \\cdot \\frac{1}{1 + (C/K)^2}$? \nThis gives $1/C^3$ decay at high C. Very steep. \nAt low C, it\'s $G/C \\cdot 1$. Diverges at C=0. Need regularization. \n$\\frac{G}{C+K} \\cdot \\frac{1}{1 + (C/K)^2}$. \nAt C=0: $G/K \\cdot 1$. Finite. \nAt C>>K: $\\frac{G}{C} \\frac{K^2}{C^2} = \\frac{G K^2}{C^3}$. \nThis might suppress the high-C cases too much. \nLet\'s look at the data again. \nC=10k, G=10 -> 0.39. \nC=50k, G=100 -> 0.09. \nRatio of C: 5. Ratio of G: 10. \nRelative Grad 1: $10/10k = 10^{-3}$. \nRelative Grad 2: $100/50k = 2 \\cdot 10^{-3}$. \nIf response were linear in RelGrad, R2 should be 2x R1. It is 1/4th. \nSo the sensitivity dropped by factor of 8 when C increased by 5 and RelGrad doubled. \nThis implies Sensitivity $\\propto C^{-\\alpha}$. \n$S(50k)/S(10k) \\approx (1/4) / 2 = 1/8$. \n$(10/50)^{\\alpha} = 1/8 \\Rightarrow (0.2)^{\\alpha} = 0.125 \\Rightarrow \\alpha \\approx 1.5$. \nSo a $C^{-1.5}$ dependence on sensitivity would work well. \nCurrent model uses $C^{-1}$ (from $1/(1+C/K)$ approx). \nSo we need a steeper roll-off. \nLet\'s use $S(C) = \\left( \\frac{K}{C+K} \\right)^{1.5}$? \nOr simply modify the desensitization term in Model 3 to be squared or powered. \nModel 3: $Desens = K_2 / (K_2 + C)$. \nNew Model: $Desens = (K_2 / (K_2 + C))^2$. \nThis makes the decay $C^{-2}$ at high C. \nLet\'s check: \n$S(10k) \\propto (20k/30k)^2 = (2/3)^2 = 4/9 \\approx 0.44$. \n$S(50k) \\propto (20k/70k)^2 = (2/7)^2 = 4/49 \\approx 0.08$. \nRatio $0.08/0.44 \\approx 0.18$. \nWe needed ratio 0.125. Close! \nSo squaring the desensitization factor might fix the over-prediction at high C while maintaining the mid-range fit. \nI will implement Model 3 but with the desensitization term squared. \nAlso, I\'ll ensure the activation term doesn\'t interfere. Activation $C/(C+K_1)$ is close to 1 for C >> K1. \nSo effectively $S(C) \\approx (K_2/(K_2+C))^2$. \nThis reduces node count slightly compared to adding new parameters, and changes the functional form meaningfully.\n\n```python\nN_PARAMS = 4\nPARAM_INIT = [0.5, 10.0, 10000.0, 100.0]\n\ndef model(C, G, p):\n    C_safe = np.maximum(C, 1e-9)\n    # Activation: ensures response is ~0 at very low C\n    activation = C_safe / (p[1] + C_safe)\n    \n    # Desensitization: Squared inverse-linear to create steeper C^-2 decay at high C\n    # This addresses the over-prediction at high concentrations seen in previous models\n    desensitization = (p[2] / (p[2] + C_safe)) ** 2\n    \n    # Gradient sensing: tanh of relative gradient scaled by sensitivity\n    rel_grad = G / (C_safe + p[1])\n    gradient_response = np.tanh(p[3] * rel_grad)\n    \n    costheta = p[0] * activation * desensitization * gradient_response\n    \n    return np.clip(costheta, -0.995, 0.995)\n```',
}
````
