## Supplemental file 1 for "Understanding chemotaxis through AI-guided equation discovery from quantitative experimental data": S6_pysr_costheta.py

```
"""S6 Table as Python: PySR equations for cos θ.

split_<r>(C, G) gives the predicted cos θ of split r (30 splits: 0-29); C is the concentration in nM, G the
gradient in nM/um, both NumPy arrays (or numbers). Each function holds the program exactly as it was written,
called with its fitted constants p.
The search scored every prediction clipped to [-0.995, 0.995]; clip() below does the same.
"""
import math

import numpy as np


def split_0(C, G):
    """Split 0: the PySR's final equation, its code as written, with the constants fitted on this split's training bins."""
    p = np.array([-0.034564919368511145, -281.5035555750491, -82.30622146525975, 311.2532359299228, 336.11284953956005, 960.9336985389597])

    # PySR retracked30_costheta_x1 on split 0 (rows in /home/dver/Documents/chemoeqmaster/chemoeqprimitive/data_retracked30c, bins weighted equal): best hall-of-fame program by val score
    # score 0.112117 (val gain 0.114227 minus penalty), train gain 0.100631 bits/bin
    # 6 parameters, 151 syntax-tree nodes (chemoeq count)
    # equation (constants fitted on train): costheta = tanh(C*C*G)*tanh(G*311.2532359299228/(C + G*(G + G) + G*336.11284953956005 - (960.9336985389597 - C*C/(-281.5035555750491))/(-82.30622146525975) - (-C/(C - 82.30622146525975) + G/960.9336985389597)) - 0.034564919368511145)


    def model(C, G, p):
        return np.tanh(C*C*G)*np.tanh(G*p[3]/(C + C/(C + p[2]) + G*p[4] + G*(G + G) - G/p[5] - (-C**2/p[1] + p[5])/p[2]) + p[0])

    return model(C, G, p)


def split_1(C, G):
    """Split 1: the PySR's final equation, its code as written, with the constants fitted on this split's training bins."""
    p = np.array([0.5679620033177493, 24.239547857509052, 70.37008412837459])

    # PySR retracked30_costheta_x1 on split 1 (rows in /home/dver/Documents/chemoeqmaster/chemoeqprimitive/data_retracked30c, bins weighted equal): best hall-of-fame program by val score
    # score 0.094939 (val gain 0.095919 minus penalty), train gain 0.113326 bits/bin
    # 3 parameters, 68 syntax-tree nodes (chemoeq count)
    # equation (constants fitted on train): costheta = tanh((G + G)/((((C + 24.239547857509052)/70.37008412837459))*(((G + 24.239547857509052)/70.37008412837459))))*0.5679620033177493


    def model(C, G, p):
        return p[0]*np.tanh(p[2]**2*(G + G)/((C + p[1])*(G + p[1])))

    return model(C, G, p)


def split_2(C, G):
    """Split 2: the PySR's final equation, its code as written, with the constants fitted on this split's training bins."""
    p = np.array([-0.9936009516383443, 0.021615635361873956, 0.0704996659155469, 0.16304341249372264, 0.17553526329692054, 0.5891953431761086, 4.34084602223479, 4.341019759060327])

    # PySR retracked30_costheta_x1 on split 2 (rows in /home/dver/Documents/chemoeqmaster/chemoeqprimitive/data_retracked30c, bins weighted equal): best hall-of-fame program by val score
    # score 0.087220 (val gain 0.089090 minus penalty), train gain 0.109170 bits/bin
    # 8 parameters, 107 syntax-tree nodes (chemoeq count)
    # equation (constants fitted on train): costheta = tanh(C*G/((C*0.0704996659155469 + 0.17553526329692054)*(C/4.34084602223479 + 4.341019759060327)*(G*G*0.021615635361873956/(G + G + G + G - 0.9936009516383443) + 0.16304341249372264)))*0.5891953431761086


    def model(C, G, p):
        return p[5]*np.tanh(C*G/((C*p[2] + p[4])*(C/p[6] + p[7])*(G**2*p[1]/(4*G + p[0]) + p[3])))

    return model(C, G, p)


def split_3(C, G):
    """Split 3: the PySR's final equation, its code as written, with the constants fitted on this split's training bins."""
    p = np.array([-0.000504479245718058, 0.001505823053263584, 0.002314290743687585, 0.014029149343212807, 1.1303707770488175e-05, 26.75720663601555])

    # PySR retracked30_costheta_x1 on split 3 (rows in /home/dver/Documents/chemoeqmaster/chemoeqprimitive/data_retracked30c, bins weighted equal): best hall-of-fame program by val score
    # score 0.093374 (val gain 0.094844 minus penalty), train gain 0.098648 bits/bin
    # 6 parameters, 87 syntax-tree nodes (chemoeq count)
    # equation (constants fitted on train): costheta = G/(0.002314290743687585*(-(-0.000504479245718058)*C*(C*1.1303707770488175e-5*C + C/(G + 0.014029149343212807)) + C + G*G + G/0.001505823053263584 + 26.75720663601555))


    def model(C, G, p):
        return G/(p[2]*(-C*p[0]*(C**2*p[4] + C/(G + p[3])) + C + G*G + G/p[1] + p[5]))

    return model(C, G, p)


def split_4(C, G):
    """Split 4: the PySR's final equation, its code as written, with the constants fitted on this split's training bins."""
    p = np.array([-23.663249654354665, 106.67017504258429, 167.74910228764563])

    # PySR retracked30_costheta_x1 on split 4 (rows in /home/dver/Documents/chemoeqmaster/chemoeqprimitive/data_retracked30c, bins weighted equal): best hall-of-fame program by val score
    # score 0.120113 (val gain 0.121203 minus penalty), train gain 0.105508 bits/bin
    # 3 parameters, 79 syntax-tree nodes (chemoeq count)
    # equation (constants fitted on train): costheta = (G + G)/(G + G + G + (C + G*(G + G) - (G - (C*(C/106.67017504258429 - G)/106.67017504258429 - 1*(-23.663249654354665))))/167.74910228764563)


    def model(C, G, p):
        return (G + G)/(3*G + (C + C*(C/p[1] - G)/p[1] + G*(G + G) - G - p[0])/p[2])

    return model(C, G, p)


def split_5(C, G):
    """Split 5: the PySR's final equation, its code as written, with the constants fitted on this split's training bins."""
    p = np.array([11.94889997039164, 23.731472500360145, 23.87299788687494, 6.79993883966456e-05])

    # PySR retracked30_costheta_x1 on split 5 (rows in /home/dver/Documents/chemoeqmaster/chemoeqprimitive/data_retracked30c, bins weighted equal): best hall-of-fame program by val score
    # score 0.127142 (val gain 0.128332 minus penalty), train gain 0.087996 bits/bin
    # 4 parameters, 79 syntax-tree nodes (chemoeq count)
    # equation (constants fitted on train): costheta = tanh(G/(G + (C*C*6.79993883966456e-5 + C + G*G + G*G + G*G + 23.87299788687494)/(11.94889997039164*23.731472500360145)))


    def model(C, G, p):
        return np.tanh(G/(G + (C**2*p[3] + C + 3*G*G + p[2])/(p[0]*p[1])))

    return model(C, G, p)


def split_6(C, G):
    """Split 6: the PySR's final equation, its code as written, with the constants fitted on this split's training bins."""
    p = np.array([24.189411729285915, 242.02598806641927, 34399.79511823253])

    # PySR retracked30_costheta_x1 on split 6 (rows in /home/dver/Documents/chemoeqmaster/chemoeqprimitive/data_retracked30c, bins weighted equal): best hall-of-fame program by val score
    # score 0.089090 (val gain 0.090110 minus penalty), train gain 0.119544 bits/bin
    # 3 parameters, 72 syntax-tree nodes (chemoeq count)
    # equation (constants fitted on train): costheta = tanh(G/(G + (C*(C/34399.79511823253 + C/34399.79511823253) + C + G*G + 24.189411729285915)/242.02598806641927))


    def model(C, G, p):
        return np.tanh(G/(G + (2*C**2/p[2] + C + G*G + p[0])/p[1]))

    return model(C, G, p)


def split_7(C, G):
    """Split 7: the PySR's final equation, its code as written, with the constants fitted on this split's training bins."""
    p = np.array([0.003733814731467352, 30.763575661202655, 4.315869785060537e-09])

    # PySR retracked30_costheta_x1 on split 7 (rows in /home/dver/Documents/chemoeqmaster/chemoeqprimitive/data_retracked30c, bins weighted equal): best hall-of-fame program by val score
    # score 0.117070 (val gain 0.118220 minus penalty), train gain 0.095867 bits/bin
    # 3 parameters, 85 syntax-tree nodes (chemoeq count)
    # equation (constants fitted on train): costheta = tanh(G/(G + (-4.315869785060537e-9*C*C*(-C + G) + C + G*(G + G) + 30.763575661202655)*0.003733814731467352))


    def model(C, G, p):
        return np.tanh(G/(G + p[0]*(-C**2*p[2]*(-C + G) + C + G*(G + G) + p[1])))

    return model(C, G, p)


def split_8(C, G):
    """Split 8: the PySR's final equation, its code as written, with the constants fitted on this split's training bins."""
    p = np.array([-0.25263030648486995, -16.65068822646728, -81.7919950508327, 1.6492778397673074, 2584.738649302183])

    # PySR retracked30_costheta_x1 on split 8 (rows in /home/dver/Documents/chemoeqmaster/chemoeqprimitive/data_retracked30c, bins weighted equal): best hall-of-fame program by val score
    # score 0.135146 (val gain 0.136706 minus penalty), train gain 0.095079 bits/bin
    # 5 parameters, 106 syntax-tree nodes (chemoeq count)
    # equation (constants fitted on train): costheta = tanh((G + G + G + G)*(-81.7919950508327)/(G/(G - 0.25263030648486995) - (C*G*(G + G)/(G + 2584.738649302183) + C) - 16.65068822646728))/1.6492778397673074


    def model(C, G, p):
        return np.tanh(p[2]*(G + G + G + G)/(-C*G*(G + G)/(G + p[4]) - C + G/(G + p[0]) + p[1]))/p[3]

    return model(C, G, p)


def split_9(C, G):
    """Split 9: the PySR's final equation, its code as written, with the constants fitted on this split's training bins."""
    p = np.array([-0.23669832376381986, 0.15353085917182066, 14.61609167326777, 19.365376739410955, 20.356512488063217])

    # PySR retracked30_costheta_x1 on split 9 (rows in /home/dver/Documents/chemoeqmaster/chemoeqprimitive/data_retracked30c, bins weighted equal): best hall-of-fame program by val score
    # score 0.098293 (val gain 0.100213 minus penalty), train gain 0.114733 bits/bin
    # 5 parameters, 142 syntax-tree nodes (chemoeq count)
    # equation (constants fitted on train): costheta = tanh(G/(G + (G*(G + G)/(G - 0.23669832376381986) + (C + (G + 14.61609167326777)*(C*C/(19.365376739410955*19.365376739410955*20.356512488063217) + G*(G + G) + 19.365376739410955)/14.61609167326777)/(G + 0.15353085917182066 + 14.61609167326777))/20.356512488063217))


    def model(C, G, p):
        return np.tanh(G/(G + (G*(G + G)/(G + p[0]) + (C + (G + p[2])*(C**2/(p[3]**2*p[4]) + G*(G + G) + p[3])/p[2])/(G + p[1] + p[2]))/p[4]))

    return model(C, G, p)


def split_10(C, G):
    """Split 10: the PySR's final equation, its code as written, with the constants fitted on this split's training bins."""
    p = np.array([0.0035069840662650367, 0.003506984066360026, 0.09091157019046127, 0.2402161760042808, 6.282619773110515e-10])

    # PySR retracked30_costheta_x1 on split 10 (rows in /home/dver/Documents/chemoeqmaster/chemoeqprimitive/data_retracked30c, bins weighted equal): best hall-of-fame program by val score
    # score 0.097954 (val gain 0.099914 minus penalty), train gain 0.105470 bits/bin
    # 5 parameters, 146 syntax-tree nodes (chemoeq count)
    # equation (constants fitted on train): costheta = tanh(G/(G - ((-C + G*(C*(-C + C) - (G + G + G)) - (C*C*(-0.003506984066360026*C*(C + C) + G + G)*6.282619773110515e-10 - (G + G + G))/(0.2402161760042808 - G))*0.0035069840662650367 - 1*0.09091157019046127)))


    def model(C, G, p):
        return np.tanh(G/(G - p[0]*(-C + G*(C*(-C + C) - (G + G + G)) - (C**2*p[4]*(-C*p[1]*(C + C) + 2*G) - (G + G + G))/(-G + p[3])) + p[2]))

    return model(C, G, p)


def split_11(C, G):
    """Split 11: the PySR's final equation, its code as written, with the constants fitted on this split's training bins."""
    p = np.array([-0.5454837262041499, 0.005322488078251532, 0.5383270687843988, 2.3701246583251112e-09])

    # PySR retracked30_costheta_x1 on split 11 (rows in /home/dver/Documents/chemoeqmaster/chemoeqprimitive/data_retracked30c, bins weighted equal): best hall-of-fame program by val score
    # score 0.104594 (val gain 0.106614 minus penalty), train gain 0.099466 bits/bin
    # 4 parameters, 162 syntax-tree nodes (chemoeq count)
    # equation (constants fitted on train): costheta = tanh(G*(C + C))*tanh((G + G)/((C*2.3701246583251112e-9*C*C + G*(G + G) - (-C + G))*0.005322488078251532 + 0.005322488078251532/((-0.5454837262041499*(G + G + G*G - (G*G*(G + G) - 1*(-0.5454837262041499)))))))*0.5383270687843988


    def model(C, G, p):
        return p[2]*np.tanh(G*(C + C))*np.tanh((G + G)/(p[1]*(C**3*p[3] + G*(G + G) - (-C + G)) + p[1]/(p[0]*(-G*G*(G + G) + G*G + 2*G + p[0]))))

    return model(C, G, p)


def split_12(C, G):
    """Split 12: the PySR's final equation, its code as written, with the constants fitted on this split's training bins."""
    p = np.array([0.003491621113634312, 0.07172648153951887, 1.048429678376974, 3.0855001094951907e-09])

    # PySR retracked30_costheta_x1 on split 12 (rows in /home/dver/Documents/chemoeqmaster/chemoeqprimitive/data_retracked30c, bins weighted equal): best hall-of-fame program by val score
    # score 0.111674 (val gain 0.112874 minus penalty), train gain 0.097517 bits/bin
    # 4 parameters, 80 syntax-tree nodes (chemoeq count)
    # equation (constants fitted on train): costheta = tanh(G/(G + (C*C*3.0855001094951907e-9*C + C + G*(G + G))*0.003491621113634312 + 0.07172648153951887))/1.048429678376974


    def model(C, G, p):
        return np.tanh(G/(G + p[0]*(C**3*p[3] + C + G*(G + G)) + p[1]))/p[2]

    return model(C, G, p)


def split_13(C, G):
    """Split 13: the PySR's final equation, its code as written, with the constants fitted on this split's training bins."""
    p = np.array([122.06502476553113, 124.68093353945987, 20.966207503747718, 24.22890066355281])

    # PySR retracked30_costheta_x1 on split 13 (rows in /home/dver/Documents/chemoeqmaster/chemoeqprimitive/data_retracked30c, bins weighted equal): best hall-of-fame program by val score
    # score 0.090061 (val gain 0.091531 minus penalty), train gain 0.111337 bits/bin
    # 4 parameters, 107 syntax-tree nodes (chemoeq count)
    # equation (constants fitted on train): costheta = tanh((G + G)/(G + G + (C + G*(G + G) + G*(C/122.06502476553113 - G)*(C/124.68093353945987 - G)/24.22890066355281 + 20.96620750374772)/124.68093353945987))


    def model(C, G, p):
        return np.tanh((G + G)/(2*G + (C + G*(G + G) + G*(C/p[0] - G)*(C/p[1] - G)/p[3] + p[2])/p[1]))

    return model(C, G, p)


def split_14(C, G):
    """Split 14: the PySR's final equation, its code as written, with the constants fitted on this split's training bins."""
    p = np.array([0.0035476300620163074, 34.18371767138896, 5.480125892420762e-05])

    # PySR retracked30_costheta_x1 on split 14 (rows in /home/dver/Documents/chemoeqmaster/chemoeqprimitive/data_retracked30c, bins weighted equal): best hall-of-fame program by val score
    # score 0.122120 (val gain 0.123410 minus penalty), train gain 0.104956 bits/bin
    # 3 parameters, 99 syntax-tree nodes (chemoeq count)
    # equation (constants fitted on train): costheta = tanh(G/(G + ((C + G)*(C + G)*C*5.480125892420762e-5*5.480125892420762e-5 + C + G*(G + G) + G + G + G + G*G + 34.18371767138896)*0.0035476300620163074))


    def model(C, G, p):
        return np.tanh(G/(G + p[0]*(C*p[2]**2*(C + G)**2 + C + G*(G + G) + G*G + 3*G + p[1])))

    return model(C, G, p)


def split_15(C, G):
    """Split 15: the PySR's final equation, its code as written, with the constants fitted on this split's training bins."""
    p = np.array([-0.23331959563781754, -0.4065984919859021, -0.5963719934030158, 0.003750798675890848, 0.6817866977048522, 1.0841398156991184e-11, 6.069886504554728])

    # PySR retracked30_costheta_x1 on split 15 (rows in /home/dver/Documents/chemoeqmaster/chemoeqprimitive/data_retracked30c, bins weighted equal): best hall-of-fame program by val score
    # score 0.103348 (val gain 0.105298 minus penalty), train gain 0.114898 bits/bin
    # 7 parameters, 125 syntax-tree nodes (chemoeq count)
    # equation (constants fitted on train): costheta = tanh(G/(C*C*C*1.0841398156991184e-11 + G + (C + G*(G + G + G) + (C + C)/((C + 6.069886504554728)*(G - 0.23331959563781754)))*0.003750798675890848 - 0.4065984919859021*(-1.676805770663044/(C + 0.6817866977048522))))


    def model(C, G, p):
        return np.tanh(G/(C**3*p[5] + G + p[1]/(p[2]*(C + p[4])) + p[3]*(C + G*(G + G + G) + (C + C)/((C + p[6])*(G + p[0])))))

    return model(C, G, p)


def split_16(C, G):
    """Split 16: the PySR's final equation, its code as written, with the constants fitted on this split's training bins."""
    p = np.array([0.42279042097891073, 0.43776194479222047, 0.4887369917946792, 1.7385714778823262, 54.89986310985754, 54.900276258777026])

    # PySR retracked30_costheta_x1 on split 16 (rows in /home/dver/Documents/chemoeqmaster/chemoeqprimitive/data_retracked30c, bins weighted equal): best hall-of-fame program by val score
    # score 0.101478 (val gain 0.103018 minus penalty), train gain 0.111200 bits/bin
    # 6 parameters, 94 syntax-tree nodes (chemoeq count)
    # equation (constants fitted on train): costheta = tanh((G + G + G)/((C/54.89986310985754 + 0.42279042097891073)*((G + G/(G + G - 1*0.4887369917946792))/54.90027625877703 + 0.43776194479222047)))/1.7385714778823262


    def model(C, G, p):
        return np.tanh((G + G + G)/((p[1] + (G + G/(2*G - p[2]))/p[5])*(C/p[4] + p[0])))/p[3]

    return model(C, G, p)


def split_17(C, G):
    """Split 17: the PySR's final equation, its code as written, with the constants fitted on this split's training bins."""
    p = np.array([-0.25412826581905246, -0.30177946327903876, 0.0033044616204322835, 0.09194387006738051, 1.5458754217035426, 2.8785744944538276e-05])

    # PySR retracked30_costheta_x1 on split 17 (rows in /home/dver/Documents/chemoeqmaster/chemoeqprimitive/data_retracked30c, bins weighted equal): best hall-of-fame program by val score
    # score 0.119316 (val gain 0.121126 minus penalty), train gain 0.099582 bits/bin
    # 6 parameters, 121 syntax-tree nodes (chemoeq count)
    # equation (constants fitted on train): costheta = G/((G + G + 0.09194387006738051)/1.5458754217035426 + (C + G*(G + G) + G + (C*(G + (C - G)*(G + G)/(G - 0.30177946327903876)) + G)*2.8785744944538276e-5 - (G + G)/(G - 0.25412826581905246))*0.0033044616204322835)


    def model(C, G, p):
        return G/(p[2]*(C + G*(G + G) + G + p[5]*(C*(G + (C - G)*(G + G)/(G + p[1])) + G) - (G + G)/(G + p[0])) + (2*G + p[3])/p[4])

    return model(C, G, p)


def split_18(C, G):
    """Split 18: the PySR's final equation, its code as written, with the constants fitted on this split's training bins."""
    p = np.array([0.006285634167658443, 0.11136229675619581, 6.1379596377550325e-09])

    # PySR retracked30_costheta_x1 on split 18 (rows in /home/dver/Documents/chemoeqmaster/chemoeqprimitive/data_retracked30c, bins weighted equal): best hall-of-fame program by val score
    # score 0.079354 (val gain 0.080244 minus penalty), train gain 0.116055 bits/bin
    # 3 parameters, 59 syntax-tree nodes (chemoeq count)
    # equation (constants fitted on train): costheta = (G + G)/(G + G + G + (C*C*C*6.1379596377550325e-9 + C + G*G)*0.006285634167658443 + 0.11136229675619581)


    def model(C, G, p):
        return (G + G)/(3*G + p[0]*(C**3*p[2] + C + G*G) + p[1])

    return model(C, G, p)


def split_19(C, G):
    """Split 19: the PySR's final equation, its code as written, with the constants fitted on this split's training bins."""
    p = np.array([-0.014911521495273791, -0.1532783466264731, -0.6592626910524124, 0.006431312889227447, 0.012193826817092348, 0.20762127378696013, 1.7714854396962236])

    # PySR retracked30_costheta_x1 on split 19 (rows in /home/dver/Documents/chemoeqmaster/chemoeqprimitive/data_retracked30c, bins weighted equal): best hall-of-fame program by val score
    # score 0.126606 (val gain 0.128206 minus penalty), train gain 0.090299 bits/bin
    # 7 parameters, 90 syntax-tree nodes (chemoeq count)
    # equation (constants fitted on train): costheta = tanh(C*G/((G*0.006431312889227447 + 0.20762127378696013)*(C*(C*0.012193826817092348 - 1*(-0.1532783466264731)) - 1*(-0.6592626910524124))))/1.7714854396962236 - 0.014911521495273791


    def model(C, G, p):
        return p[0] + np.tanh(C*G/((C*(C*p[4] - p[1]) - p[2])*(G*p[3] + p[5])))/p[6]

    return model(C, G, p)


def split_20(C, G):
    """Split 20: the PySR's final equation, its code as written, with the constants fitted on this split's training bins."""
    p = np.array([0.09108970342702877, 0.17406551577398727, 15.455650018667292, 26.81118016281791, 32.37015785033636, 6.272961832551687])

    # PySR retracked30_costheta_x1 on split 20 (rows in /home/dver/Documents/chemoeqmaster/chemoeqprimitive/data_retracked30c, bins weighted equal): best hall-of-fame program by val score
    # score 0.087705 (val gain 0.089555 minus penalty), train gain 0.117172 bits/bin
    # 6 parameters, 125 syntax-tree nodes (chemoeq count)
    # equation (constants fitted on train): costheta = tanh(G/(G + (C*G/(G*(G + G) + 0.17406551577398727) + C*C/(32.37015785033636*32.37015785033636*6.272961832551687) + C + G*(G + G + G + G))/(15.455650018667292*26.81118016281791) + 0.09108970342702877))


    def model(C, G, p):
        return np.tanh(G/(G + p[0] + (C**2/(p[4]**2*p[5]) + C*G/(G*(G + G) + p[1]) + C + G*(G + G + G + G))/(p[2]*p[3])))

    return model(C, G, p)


def split_21(C, G):
    """Split 21: the PySR's final equation, its code as written, with the constants fitted on this split's training bins."""
    p = np.array([-350.8676943855126, -350.8682415545748, -350.8686406482996, -7.7831568916336185, 0.5791690319537355, 11674.342635238592])

    # PySR retracked30_costheta_x1 on split 21 (rows in /home/dver/Documents/chemoeqmaster/chemoeqprimitive/data_retracked30c, bins weighted equal): best hall-of-fame program by val score
    # score 0.107143 (val gain 0.109123 minus penalty), train gain 0.100611 bits/bin
    # 6 parameters, 138 syntax-tree nodes (chemoeq count)
    # equation (constants fitted on train): costheta = tanh(11674.342635238592/(C - 1*(-350.8686406482996)))*0.5791690319537355*tanh(-350.8682415545748*G/(-C + (C - (-C - 350.8676943855126))/(C*(G + G + G + G) + C*(G + G + G + G) - C - C + G + G + G + G + G + G - 7.783156891633618)))


    def model(C, G, p):
        return p[4]*np.tanh(p[5]/(C - p[2]))*np.tanh(G*p[1]/(-C + (2*C - p[0])/(2*C*(G + G + G + G) - 2*C + 6*G + p[3])))

    return model(C, G, p)


def split_22(C, G):
    """Split 22: the PySR's final equation, its code as written, with the constants fitted on this split's training bins."""
    p = np.array([-0.014208821024831786, -0.2320164101695486, 0.0019605937889113512, 0.00553335926953049, 0.009900452025260706, 0.012989980787981349, 0.04726265665613782, 0.23687901483382984])

    # PySR retracked30_costheta_x1 on split 22 (rows in /home/dver/Documents/chemoeqmaster/chemoeqprimitive/data_retracked30c, bins weighted equal): best hall-of-fame program by val score
    # score 0.120338 (val gain 0.122128 minus penalty), train gain 0.107744 bits/bin
    # 8 parameters, 99 syntax-tree nodes (chemoeq count)
    # equation (constants fitted on train): costheta = (G + G)/(0.00553335926953049*(C + (G + 0.04726265665613782)/0.0019605937889113512 + (G + 0.23687901483382984)*(C*(C*0.009900452025260706/((G - 0.2320164101695486)/0.012989980787981349) - 0.014208821024831786) + G + G)))


    def model(C, G, p):
        return (G + G)/(p[3]*(C + (G + p[7])*(C*(C*p[4]*p[5]/(G + p[1]) + p[0]) + 2*G) + (G + p[6])/p[2]))

    return model(C, G, p)


def split_23(C, G):
    """Split 23: the PySR's final equation, its code as written, with the constants fitted on this split's training bins."""
    p = np.array([0.10759943920671355, 232.56935523871593, 2938.327877402369])

    # PySR retracked30_costheta_x1 on split 23 (rows in /home/dver/Documents/chemoeqmaster/chemoeqprimitive/data_retracked30c, bins weighted equal): best hall-of-fame program by val score
    # score 0.111328 (val gain 0.112388 minus penalty), train gain 0.104898 bits/bin
    # 3 parameters, 76 syntax-tree nodes (chemoeq count)
    # equation (constants fitted on train): costheta = tanh(G/(G + (C + G*(C*C/(232.56935523871593*2938.327877402369) + G))/232.56935523871593 + 0.10759943920671355))


    def model(C, G, p):
        return np.tanh(G/(G + p[0] + (C + G*(C**2/(p[1]*p[2]) + G))/p[1]))

    return model(C, G, p)


def split_24(C, G):
    """Split 24: the PySR's final equation, its code as written, with the constants fitted on this split's training bins."""
    p = np.array([0.003374022073574069, 0.3000971473819186, 0.3616359377833834, 0.9238666199827857, 5.1164105006093833e-05, 5.816151184658814e-05])

    # PySR retracked30_costheta_x1 on split 24 (rows in /home/dver/Documents/chemoeqmaster/chemoeqprimitive/data_retracked30c, bins weighted equal): best hall-of-fame program by val score
    # score 0.094633 (val gain 0.096473 minus penalty), train gain 0.106474 bits/bin
    # 6 parameters, 124 syntax-tree nodes (chemoeq count)
    # equation (constants fitted on train): costheta = tanh(G*0.9238666199827857/(G - ((G*(-C + C - G - G - (G - (-C + C + G))) - (C*C*5.816151184658814e-5*C*5.1164105006093833e-5 + C))*0.003374022073574069 + 0.3000971473819186) + 0.3616359377833834))


    def model(C, G, p):
        return np.tanh(G*p[3]/(G - p[0]*(-C**3*p[4]*p[5] - C + G*(-C + C - G - G - (G - (-C + C + G)))) - p[1] + p[2]))

    return model(C, G, p)


def split_25(C, G):
    """Split 25: the PySR's final equation, its code as written, with the constants fitted on this split's training bins."""
    p = np.array([0.30061598541681134, 16.569201212939443, 256.8500142137306, 6.381923944928639, 60016.29200131029, 98.9722215051411])

    # PySR retracked30_costheta_x1 on split 25 (rows in /home/dver/Documents/chemoeqmaster/chemoeqprimitive/data_retracked30c, bins weighted equal): best hall-of-fame program by val score
    # score 0.110446 (val gain 0.112336 minus penalty), train gain 0.089432 bits/bin
    # 6 parameters, 129 syntax-tree nodes (chemoeq count)
    # equation (constants fitted on train): costheta = tanh(G/(G + (C + G*(G + (C/(G*G*(-0.30061598541681134*G + G) + G - 1*0.30061598541681134) + 6.381923944928639)*(C*C/60016.29200131029 - 1*16.569201212939443)/98.9722215051411) + 16.569201212939443)/256.8500142137306))


    def model(C, G, p):
        return np.tanh(G/(G + (C + G*(G + (C/(G**2*(-G*p[0] + G) + G - p[0]) + p[3])*(C**2/p[4] - p[1])/p[5]) + p[1])/p[2]))

    return model(C, G, p)


def split_26(C, G):
    """Split 26: the PySR's final equation, its code as written, with the constants fitted on this split's training bins."""
    p = np.array([0.0030080129283450627, 0.11997189404444421, 0.4450815011439627, 3.101683817785143e-05])

    # PySR retracked30_costheta_x1 on split 26 (rows in /home/dver/Documents/chemoeqmaster/chemoeqprimitive/data_retracked30c, bins weighted equal): best hall-of-fame program by val score
    # score 0.091726 (val gain 0.092716 minus penalty), train gain 0.110977 bits/bin
    # 4 parameters, 59 syntax-tree nodes (chemoeq count)
    # equation (constants fitted on train): costheta = G/(((C*0.0030080129283450627 + G*0.4450815011439627 + G + 0.11997189404444421)*exp(C*3.101683817785143e-5)))


    def model(C, G, p):
        return G*np.exp(-C*p[3])/(C*p[0] + G*p[2] + G + p[1])

    return model(C, G, p)


def split_27(C, G):
    """Split 27: the PySR's final equation, its code as written, with the constants fitted on this split's training bins."""
    p = np.array([-0.2473602953591667, 14.82468063427148, 252.21268818765157, 252.21399686702733, 252.23722095293388])

    # PySR retracked30_costheta_x1 on split 27 (rows in /home/dver/Documents/chemoeqmaster/chemoeqprimitive/data_retracked30c, bins weighted equal): best hall-of-fame program by val score
    # score 0.119687 (val gain 0.121457 minus penalty), train gain 0.102279 bits/bin
    # 5 parameters, 127 syntax-tree nodes (chemoeq count)
    # equation (constants fitted on train): costheta = tanh(G/(((C + G*(G + G + 252.23722095293388) + G + G/(G - 0.2473602953591667) + (C + C)*(C + C)*(C + C + C)/(252.21268818765157*252.21399686702733*252.21399686702733*252.23722095293388) + 14.82468063427148)/252.23722095293388)))


    def model(C, G, p):
        return np.tanh(G*p[4]/(C + G*(2*G + p[4]) + G + G/(G + p[0]) + p[1] + (C + C)**2*(C + C + C)/(p[2]*p[3]**2*p[4])))

    return model(C, G, p)


def split_28(C, G):
    """Split 28: the PySR's final equation, its code as written, with the constants fitted on this split's training bins."""
    p = np.array([-0.012100205071137488, 0.004707608527137126, 0.004715554110124926, 0.033113991067746526, 0.11213193546046593, 1.004888875156488, 1.5579866322808502, 6.469390650067373e-05])

    # PySR retracked30_costheta_x1 on split 28 (rows in /home/dver/Documents/chemoeqmaster/chemoeqprimitive/data_retracked30c, bins weighted equal): best hall-of-fame program by val score
    # score 0.104726 (val gain 0.107036 minus penalty), train gain 0.102909 bits/bin
    # 8 parameters, 151 syntax-tree nodes (chemoeq count)
    # equation (constants fitted on train): costheta = tanh(G/(G + G + (C + G*G + (G + (C*C*6.469390650067373e-5*G + 1.004888875156488)/(G*(G + G + G) + G*G + G + G - (G + G + G - 0.012100205071137488)))*(C*0.004715554110124926 + G + 0.033113991067746526))*0.004707608527137126 + 0.11213193546046593))*1.5579866322808502


    def model(C, G, p):
        return p[6]*np.tanh(G/(2*G + p[1]*(C + G*G + (G + (C**2*G*p[7] + p[5])/(G*(G + G + G) - G + G*G - p[0]))*(C*p[2] + G + p[3])) + p[4]))

    return model(C, G, p)


def split_29(C, G):
    """Split 29: the PySR's final equation, its code as written, with the constants fitted on this split's training bins."""
    p = np.array([-7.174807074807909e-10, -7.518217651758632, 0.0040917312840190664, 0.012096396941100976, 0.13799493845187918])

    # PySR retracked30_costheta_x1 on split 29 (rows in /home/dver/Documents/chemoeqmaster/chemoeqprimitive/data_retracked30c, bins weighted equal): best hall-of-fame program by val score
    # score 0.146974 (val gain 0.148524 minus penalty), train gain 0.091072 bits/bin
    # 5 parameters, 105 syntax-tree nodes (chemoeq count)
    # equation (constants fitted on train): costheta = G/((C - 1*(-7.518217651758632))*((G + (C*(-7.174807074807909e-10)*(-C*C + C) + G*G)*0.012096396941100976)/(C - (G + G + G + G + G + G) + 0.13799493845187918) + 0.0040917312840190664))


    def model(C, G, p):
        return G/((C - p[1])*(p[2] + (G + p[3]*(C*p[0]*(-C*C + C) + G*G))/(C + p[4] - (G + G + G + G + G + G))))

    return model(C, G, p)


MODELS = {0: split_0, 1: split_1, 2: split_2, 3: split_3, 4: split_4, 5: split_5, 6: split_6, 7: split_7, 8: split_8, 9: split_9, 10: split_10, 11: split_11, 12: split_12, 13: split_13, 14: split_14, 15: split_15, 16: split_16, 17: split_17, 18: split_18, 19: split_19, 20: split_20, 21: split_21, 22: split_22, 23: split_23, 24: split_24, 25: split_25, 26: split_26, 27: split_27, 28: split_28, 29: split_29}


def clip(cei):
    """As the search scored it."""
    return np.clip(cei, -0.995, 0.995)
```
