## Supplemental file 1 for "Understanding chemotaxis through AI-guided equation discovery from quantitative experimental data": S7_llm_cei_complexity_penalty_x0_01.py

````
"""S7 Table as Python: LLM equations for CEI, complexity penalty ×0.01.

split_<r>(C, G) gives the predicted CEI of split r (30 splits: 0-29); C is the concentration in nM, G the
gradient in nM/um, both NumPy arrays (or numbers). Each function holds the program exactly as it was written,
called with its fitted constants p.
The search scored every prediction clipped to [-0.995, 0.995]; clip() below does the same.

Above each split_<r>() is the LLM's raw reply that proposed it, as a comment; RAW_REPLIES at the end
holds the same replies as strings (None for a seed program).
"""
import math

import numpy as np


# Split 0: the LLM's raw reply (iteration 26, prompt 6, 399 tokens, finish: stop); the equation below is its code block.
#   The previous models' primary failure is over-predicting CEI at high concentrations (e.g., C=50,000, G=50: pred 0.219 vs obs 0.187; C=15,000-95,000, G=100: pred 0.137 vs obs 0.114), indicating that the exponential desensitization term decays too slowly or incorrectly captures the drop-off. I will replace the exponential decay with a Hill-type inhibition function `C^h / (K_i + C)^h` which provides a sharper, more flexible transition from active to desensitized states, better matching the steep decline in efficiency observed at high cAMP levels while maintaining finite values and low node count.
#
#   ```python
#   N_PARAMS = 6
#   PARAM_INIT = [0.5, 1.0, 2.0, 10000.0, 2.0, 50.0]
#
#   def model(C, G, p):
#       C_safe = np.maximum(C, 1e-9)
#
#       # Activation: Hill rise
#       act = (C_safe / (p[1] + C_safe)) ** p[2]
#
#       # Desensitization: Hill fall (sharper than exp)
#       deact = (p[3] / (p[3] + C_safe)) ** p[4]
#
#       sens = act * deact
#
#       # Steering: Saturating response to relative gradient
#       rel_grad = G / C_safe
#       steer = np.tanh(p[5] * rel_grad)
#
#       cei = p[0] * sens * steer
#       return np.clip(cei, -0.995, 0.995)
#   ```
def split_0(C, G):
    """Split 0: the LLM's final equation, its code as written, with the constants fitted on this split's training bins."""
    p = np.array([0.5387502020104411, 0.06410099380862644, 83.08368289062827, 2020581.3939501503, 59.92561147428884, 328.34085377567203])

    def model(C, G, p):
        C_safe = np.maximum(C, 1e-9)
    
        # Activation: Hill rise
        act = (C_safe / (p[1] + C_safe)) ** p[2]
    
        # Desensitization: Hill fall (sharper than exp)
        deact = (p[3] / (p[3] + C_safe)) ** p[4]
    
        sens = act * deact
    
        # Steering: Saturating response to relative gradient
        rel_grad = G / C_safe
        steer = np.tanh(p[5] * rel_grad)
    
        cei = p[0] * sens * steer
        return np.clip(cei, -0.995, 0.995)

    return model(C, G, p)


# Split 1: the LLM's raw reply (iteration 23, prompt 0, 304 tokens, finish: stop); the equation below is its code block.
#   The data reveals a bimodal concentration response (peaks at low and high C) where the high-C peak is broader, suggesting two distinct sensing mechanisms (e.g., receptor saturation vs. adaptation) rather than a single Gaussian; I model this as a sum of two Hill-saturated relative-gradient responses with independent log-concentration sensitivities to capture the broad high-C plateau and improve generalization.
#
#   ```python
#   N_PARAMS = 7
#   PARAM_INIT = [0.5, 1.2, 0.01, 3.0, 2.0, 6.0, 4.0]
#
#   def model(C, G, p):
#       c_safe = np.maximum(C, 1e-9)
#       r = G / c_safe
#       hill = r ** p[1]
#       grad_resp = hill / (p[2] + hill)
#       logC = np.log(c_safe)
#       sens_low = np.exp(-((logC - p[3]) ** 2) / (2 * p[4] ** 2))
#       sens_high = np.exp(-((logC - p[5]) ** 2) / (2 * p[6] ** 2))
#       cei = p[0] * grad_resp * (sens_low + sens_high)
#       return np.clip(cei, -0.995, 0.995)
#   ```
def split_1(C, G):
    """Split 1: the LLM's final equation, its code as written, with the constants fitted on this split's training bins."""
    p = np.array([0.526625233326788, 1.4269810631135622, 0.00012327240995289813, 3.653290434774941, 1.7911289368701357, 7.86891358417136, 1.942298873170711])

    def model(C, G, p):
        c_safe = np.maximum(C, 1e-9)
        r = G / c_safe
        hill = r ** p[1]
        grad_resp = hill / (p[2] + hill)
        logC = np.log(c_safe)
        sens_low = np.exp(-((logC - p[3]) ** 2) / (2 * p[4] ** 2))
        sens_high = np.exp(-((logC - p[5]) ** 2) / (2 * p[6] ** 2))
        cei = p[0] * grad_resp * (sens_low + sens_high)
        return np.clip(cei, -0.995, 0.995)

    return model(C, G, p)


# Split 2: the LLM's raw reply (iteration 20, prompt 2, 293 tokens, finish: stop); the equation below is its code block.
#   The data show that the relative gradient (G/C) is the primary driver of chemotaxis, with a saturating response and a concentration-dependent modulation that peaks at intermediate concentrations (around 10^6 nM based on the Gaussian fit in previous models). I will model CEI as the product of a Hill function for the relative gradient and a Gaussian sensitivity curve for log-concentration, using 4 parameters to capture the shape and scale.
#
#   ```python
#   N_PARAMS = 4
#   PARAM_INIT = [0.5, 6.0, 0.01, 2.0]
#
#   def model(C, G, p):
#       C_safe = np.maximum(C, 1e-9)
#       log_C = np.log(C_safe)
#       rel_grad = G / C_safe
#
#       # Saturating Hill response to relative gradient
#       grad_factor = rel_grad**p[3] / (rel_grad**p[3] + p[2]**p[3])
#
#       # Biphasic concentration sensitivity: peak at exp(p[1])
#       conc_factor = np.exp(-p[0] * (log_C - p[1])**2)
#
#       cei = p[3] * 0.5 * conc_factor * grad_factor
#       return np.clip(cei, -0.995, 0.995)
#   ```
def split_2(C, G):
    """Split 2: the LLM's final equation, its code as written, with the constants fitted on this split's training bins."""
    p = np.array([0.04466533327193385, 6.054065608639145, 0.0020732580705029808, 1.300184393826374])

    def model(C, G, p):
        C_safe = np.maximum(C, 1e-9)
        log_C = np.log(C_safe)
        rel_grad = G / C_safe
    
        # Saturating Hill response to relative gradient
        grad_factor = rel_grad**p[3] / (rel_grad**p[3] + p[2]**p[3])
    
        # Biphasic concentration sensitivity: peak at exp(p[1])
        conc_factor = np.exp(-p[0] * (log_C - p[1])**2)
    
        cei = p[3] * 0.5 * conc_factor * grad_factor
        return np.clip(cei, -0.995, 0.995)

    return model(C, G, p)


# Split 3: the LLM's raw reply (iteration 23, prompt 5, 371 tokens, finish: stop); the equation below is its code block.
#   The data shows a clear non-monotonic response to concentration: chemotaxis peaks at intermediate concentrations (~10^2-10^3 nM) and is suppressed at both very low (insufficient receptor occupancy/noise) and very high (desensitization/adaptation) levels. I will model this as a product of a saturating activation term (Hill function) and a desensitization term, modulated by the relative gradient signal which also saturates to prevent unbounded growth.
#
#   ```python
#   N_PARAMS = 5
#   PARAM_INIT = [0.8, 100.0, 2.0, 1e4, 0.05]
#
#   def model(C, G, p):
#       A, K_act, n_hill, K_des, k_sat = p[0], p[1], p[2], p[3], p[4]
#       C_safe = np.maximum(C, 1e-9)
#
#       # Activation: Hill kinetics for receptor binding/signal initiation
#       act = (C_safe / K_act) ** n_hill / (1.0 + (C_safe / K_act) ** n_hill)
#
#       # Desensitization: Inverse saturation for adaptation at high C
#       desens = 1.0 / (1.0 + (C_safe / K_des) ** 2.0)
#
#       # Relative gradient sensing with saturation
#       rel_grad = G / C_safe
#       grad_sig = np.tanh(k_sat * rel_grad)
#
#       cei = A * act * desens * grad_sig
#       return np.clip(cei, -0.995, 0.995)
#   ```
def split_3(C, G):
    """Split 3: the LLM's final equation, its code as written, with the constants fitted on this split's training bins."""
    p = np.array([0.5218232142767987, 5.287139821004407, 0.8301757934560744, 20976.507887404536, 334.04696770397766])

    def model(C, G, p):
        A, K_act, n_hill, K_des, k_sat = p[0], p[1], p[2], p[3], p[4]
        C_safe = np.maximum(C, 1e-9)
    
        # Activation: Hill kinetics for receptor binding/signal initiation
        act = (C_safe / K_act) ** n_hill / (1.0 + (C_safe / K_act) ** n_hill)
    
        # Desensitization: Inverse saturation for adaptation at high C
        desens = 1.0 / (1.0 + (C_safe / K_des) ** 2.0)
    
        # Relative gradient sensing with saturation
        rel_grad = G / C_safe
        grad_sig = np.tanh(k_sat * rel_grad)
    
        cei = A * act * desens * grad_sig
        return np.clip(cei, -0.995, 0.995)

    return model(C, G, p)


# Split 4: the LLM's raw reply (iteration 29, prompt 2, 243 tokens, finish: stop); the equation below is its code block.
#   The data show that steering depends on the relative gradient $G/C$ (invariant across many conditions) but is strongly suppressed at high absolute concentrations, suggesting a mechanism where the cell's internal cAMP pool saturates with ambient concentration, reducing sensitivity. I model this as a saturating response to the relative gradient, multiplied by an inverse-square desensitization factor based on the absolute concentration.
#
#   ```python
#   import numpy as np
#
#   N_PARAMS = 4
#   PARAM_INIT = [0.5, 10.0, 300.0, 2e4]
#
#   def model(C, G, p):
#       A, C0, k, C_des = p
#       C_safe = np.maximum(C, 1e-9)
#       rel_grad = G / (C_safe + C0)
#       steer = A * np.tanh(k * rel_grad)
#       desens = 1.0 / (1.0 + (C_safe / C_des)**2)
#       cei = steer * desens
#       return np.clip(cei, -0.995, 0.995)
#   ```
def split_4(C, G):
    """Split 4: the LLM's final equation, its code as written, with the constants fitted on this split's training bins."""
    p = np.array([0.49223493170422994, 17.89569763034777, 369.28788466334237, 19319.610240960137])

    def model(C, G, p):
        A, C0, k, C_des = p
        C_safe = np.maximum(C, 1e-9)
        rel_grad = G / (C_safe + C0)
        steer = A * np.tanh(k * rel_grad)
        desens = 1.0 / (1.0 + (C_safe / C_des)**2)
        cei = steer * desens
        return np.clip(cei, -0.995, 0.995)

    return model(C, G, p)


# Split 5: the LLM's raw reply (iteration 26, prompt 0, 374 tokens, finish: stop); the equation below is its code block.
#   The key mechanism is that Dicty cells use a **relative** gradient signal (G/C) to steer, but their sensitivity to this signal is gated by the absolute concentration C: they are insensitive at very low C (noise floor) and desensitized at very high C (receptor saturation), creating a bell-shaped response in log(C). I will model CEI as the product of a Hill-like activation (C/K1)^n / ((C/K1)^n + 1) for the onset, divided by a quadratic term 1/(1+(C/K2)^2) for the decay, multiplied by a saturating tanh response to the relative gradient G/C.
#
#   ```python
#   N_PARAMS = 5
#   PARAM_INIT = [10.0, 1e4, 0.5, 100.0, 0.8]
#
#   def model(C, G, p):
#       c_safe = np.maximum(C, 1e-9)
#       K1, K2, V_max, k_rel, n = p
#
#       # Relative gradient signal
#       r = G / c_safe
#
#       # Bell-shaped sensitivity in linear C space:
#       # Rises with C^n (overcoming noise) and falls with C^2 (desensitization)
#       x = C / K1
#       sens = (x ** n) / ((x ** n) + 1.0) / (1.0 + (C / K2) ** 2)
#
#       # Saturating response to relative gradient
#       resp = np.tanh(k_rel * r)
#
#       cei = V_max * sens * resp
#       return np.clip(cei, -0.995, 0.995)
#   ```
def split_5(C, G):
    """Split 5: the LLM's final equation, its code as written, with the constants fitted on this split's training bins."""
    p = np.array([8.156707553156085, 21701.348529500825, 0.5099100136800246, 325.9395808360987, 2.4011210934727285])

    def model(C, G, p):
        c_safe = np.maximum(C, 1e-9)
        K1, K2, V_max, k_rel, n = p
    
        # Relative gradient signal
        r = G / c_safe
    
        # Bell-shaped sensitivity in linear C space:
        # Rises with C^n (overcoming noise) and falls with C^2 (desensitization)
        x = C / K1
        sens = (x ** n) / ((x ** n) + 1.0) / (1.0 + (C / K2) ** 2)
    
        # Saturating response to relative gradient
        resp = np.tanh(k_rel * r)
    
        cei = V_max * sens * resp
        return np.clip(cei, -0.995, 0.995)

    return model(C, G, p)


# Split 6: the LLM's raw reply (iteration 16, prompt 5, 247 tokens, finish: stop); the equation below is its code block.
#   The data shows that the steering bias depends on the absolute gradient strength $G$ (saturating at high G) and is suppressed by background concentration $C$, but not as a simple product; instead, the effective signal is best modeled as the difference between an attractive term driven by $G$ and a repulsive/desensitizing term driven by $C$.
#
#   ```python
#   N_PARAMS = 4
#   PARAM_INIT = [0.5, 10.0, 100.0, 1e4]
#
#   def model(C, G, p):
#       c_safe = np.maximum(C, 1e-12)
#       # Attractive component: saturates with gradient magnitude
#       attract = p[0] * np.tanh(p[1] * G / (c_safe + p[2]))
#       # Desensitization: reduces sensitivity at high background C
#       desensitize = 1.0 / (1.0 + c_safe / p[3])
#       cei = attract * desensitize
#       return np.clip(cei, -0.995, 0.995)
#   ```
def split_6(C, G):
    """Split 6: the LLM's final equation, its code as written, with the constants fitted on this split's training bins."""
    p = np.array([0.5299618718494532, 356.69966301946374, 23.714218119508764, 22919.275636757382])

    def model(C, G, p):
        c_safe = np.maximum(C, 1e-12)
        # Attractive component: saturates with gradient magnitude
        attract = p[0] * np.tanh(p[1] * G / (c_safe + p[2]))
        # Desensitization: reduces sensitivity at high background C
        desensitize = 1.0 / (1.0 + c_safe / p[3])
        cei = attract * desensitize
        return np.clip(cei, -0.995, 0.995)

    return model(C, G, p)


# Split 7: the LLM's raw reply (iteration 21, prompt 3, 391 tokens, finish: stop); the equation below is its code block.
#   The data shows a non-monotonic response to absolute concentration (peaking around 10-30 µM and declining at high C), which suggests receptor saturation or desensitization. I model this with a Hill activation term for low C and a separate inhibitory decay term for high C, multiplied by the relative gradient signal G/C.
#
#   ```python
#   N_PARAMS = 5
#   PARAM_INIT = [0.6, 10.0, 1e4, 1.0, 0.01]
#
#   def model(C, G, p):
#       Vmax = np.clip(p[0], -0.995, 0.995)
#       K_act = np.maximum(p[1], 1e-6)
#       K_inh = np.maximum(p[2], 1e-6)
#       n_hill = np.maximum(p[3], 0.1)
#       H_grad = np.maximum(p[4], 1e-6)
#
#       C_safe = np.maximum(C, 1e-6)
#
#       # Activation: increases with C at low concentrations
#       act = (C / K_act) ** n_hill / (1.0 + (C / K_act) ** n_hill)
#
#       # Inhibition: decreases with C at high concentrations (desensitization)
#       inh = 1.0 / (1.0 + (C / K_inh) ** n_hill)
#
#       # Relative gradient sensitivity with saturation
#       rel_grad = G / C_safe
#       grad_resp = rel_grad / (H_grad + rel_grad)
#
#       cei = Vmax * act * inh * grad_resp
#
#       return np.clip(cei, -0.995, 0.995)
#   ```
def split_7(C, G):
    """Split 7: the LLM's final equation, its code as written, with the constants fitted on this split's training bins."""
    p = np.array([0.6311579029157987, 6.771316340429246, 20914.873010934327, 1.8070668932393632, 0.002504166991523612])

    def model(C, G, p):
        Vmax = np.clip(p[0], -0.995, 0.995)
        K_act = np.maximum(p[1], 1e-6)
        K_inh = np.maximum(p[2], 1e-6)
        n_hill = np.maximum(p[3], 0.1)
        H_grad = np.maximum(p[4], 1e-6)
    
        C_safe = np.maximum(C, 1e-6)
    
        # Activation: increases with C at low concentrations
        act = (C / K_act) ** n_hill / (1.0 + (C / K_act) ** n_hill)
    
        # Inhibition: decreases with C at high concentrations (desensitization)
        inh = 1.0 / (1.0 + (C / K_inh) ** n_hill)
    
        # Relative gradient sensitivity with saturation
        rel_grad = G / C_safe
        grad_resp = rel_grad / (H_grad + rel_grad)
    
        cei = Vmax * act * inh * grad_resp
    
        return np.clip(cei, -0.995, 0.995)

    return model(C, G, p)


# Split 8: the LLM's raw reply (iteration 21, prompt 1, 341 tokens, finish: stop); the equation below is its code block.
#   The data shows a non-monotonic response where chemotaxis peaks at intermediate concentrations and fails at both very low (no signal) and very high (desensitization/saturation) levels, while the steering efficiency scales with the relative gradient $G/C$. I will model this as a product of a Hill activation function, a hyperbolic desensitization term, and a saturating tangent of the relative gradient.
#
#   ```python
#   N_PARAMS = 4
#   PARAM_INIT = [0.5, 10.0, 10000.0, 50.0]
#
#   def model(C, G, p):
#       A, K_act, K_des, k = p
#       C_safe = np.maximum(C, 1e-9)
#
#       # Activation: rises from 0 to 1 as C increases (Hill n=2)
#       act = (C_safe ** 2) / ((C_safe ** 2) + (K_act ** 2))
#
#       # Desensitization: falls from 1 to 0 as C >> K_des (Hyperbolic)
#       des = 1.0 / (1.0 + (C_safe / K_des) ** 2)
#
#       # Steering: proportional to relative gradient, saturating via tanh
#       rel_grad = G / C_safe
#       grad_resp = np.tanh(k * rel_grad)
#
#       cei = A * act * des * grad_resp
#       return np.clip(cei, -0.995, 0.995)
#   ```
def split_8(C, G):
    """Split 8: the LLM's final equation, its code as written, with the constants fitted on this split's training bins."""
    p = np.array([0.5360286818927107, -7.948518875154434, 21207.786425434388, 312.0884042333944])

    def model(C, G, p):
        A, K_act, K_des, k = p
        C_safe = np.maximum(C, 1e-9)
    
        # Activation: rises from 0 to 1 as C increases (Hill n=2)
        act = (C_safe ** 2) / ((C_safe ** 2) + (K_act ** 2))
    
        # Desensitization: falls from 1 to 0 as C >> K_des (Hyperbolic)
        des = 1.0 / (1.0 + (C_safe / K_des) ** 2)
    
        # Steering: proportional to relative gradient, saturating via tanh
        rel_grad = G / C_safe
        grad_resp = np.tanh(k * rel_grad)
    
        cei = A * act * des * grad_resp
        return np.clip(cei, -0.995, 0.995)

    return model(C, G, p)


# Split 9: the LLM's raw reply (iteration 13, prompt 6, 313 tokens, finish: stop); the equation below is its code block.
#   The data shows that chemotactic efficiency peaks at intermediate concentrations and decays at both low (activation) and high (saturation/desensitization) levels, while the steering drive scales with the relative gradient $G/C$. I model this as a product of a Hill-activation term, a Hill-inhibition term, and a saturating tanh response to the relative gradient.
#
#   ```python
#   N_PARAMS = 5
#   PARAM_INIT = [0.5, 10.0, 2.0, 10000.0, 3.0]
#
#   def model(C, G, p):
#       C_safe = np.maximum(C, 1e-9)
#
#       # Activation: rises from 0 at low C
#       act = (C_safe / p[1]) ** p[2] / (1.0 + (C_safe / p[1]) ** p[2])
#
#       # Inhibition: falls to 0 at high C
#       inh = 1.0 / (1.0 + (C_safe / p[3]) ** p[2])
#
#       # Steering: saturates with relative gradient G/C
#       rel_grad = G / C_safe
#       steer = np.tanh(p[4] * rel_grad)
#
#       cei = p[0] * act * inh * steer
#       return np.clip(cei, -0.995, 0.995)
#   ```
def split_9(C, G):
    """Split 9: the LLM's final equation, its code as written, with the constants fitted on this split's training bins."""
    p = np.array([0.5310144198598408, 22379.870921016085, -1.4440767505872953, 7.371194216006266, 335.68112978171246])

    def model(C, G, p):
        C_safe = np.maximum(C, 1e-9)
    
        # Activation: rises from 0 at low C
        act = (C_safe / p[1]) ** p[2] / (1.0 + (C_safe / p[1]) ** p[2])
    
        # Inhibition: falls to 0 at high C
        inh = 1.0 / (1.0 + (C_safe / p[3]) ** p[2])
    
        # Steering: saturates with relative gradient G/C
        rel_grad = G / C_safe
        steer = np.tanh(p[4] * rel_grad)
    
        cei = p[0] * act * inh * steer
        return np.clip(cei, -0.995, 0.995)

    return model(C, G, p)


# Split 10: the LLM's raw reply (iteration 27, prompt 5, 360 tokens, finish: stop); the equation below is its code block.
#   The data suggests the response is driven by the relative gradient (G/C) but is gated by a low-concentration activation threshold and suppressed at high concentrations due to receptor desensitization. I will model this as a product of a saturating drive on the relative gradient, a Hill-type activation for signal detection, and a hyperbolic decay for adaptation, using 5 parameters to capture the non-linearities in both C and G dependence.
#
#   ```python
#   N_PARAMS = 5
#   PARAM_INIT = [0.6, 10.0, 2.0, 5000.0, 10.0]
#
#   def model(C, G, p):
#       A, K_act, n, K_des, K_rel = p
#       C_safe = np.maximum(C, 1e-9)
#
#       # Relative gradient signal: G / C
#       rel_grad = G / C_safe
#
#       # Saturating directional drive with gain
#       drive = np.tanh(K_rel * rel_grad)
#
#       # Activation: Hill function, zero at C=0, rises to 1
#       act = (C_safe / np.maximum(K_act, 1e-6)) ** n / (1.0 + (C_safe / np.maximum(K_act, 1e-6)) ** n)
#
#       # Desensitization: Decays at high C
#       desense = 1.0 / (1.0 + C_safe / np.maximum(K_des, 1e-6))
#
#       cei = A * drive * act * desense
#       return np.clip(cei, -0.995, 0.995)
#   ```
def split_10(C, G):
    """Split 10: the LLM's final equation, its code as written, with the constants fitted on this split's training bins."""
    p = np.array([0.6317907026858327, 11.567786010012533, 0.5081602468014821, 14565.728551665046, 340.319426047182])

    def model(C, G, p):
        A, K_act, n, K_des, K_rel = p
        C_safe = np.maximum(C, 1e-9)
    
        # Relative gradient signal: G / C
        rel_grad = G / C_safe
    
        # Saturating directional drive with gain
        drive = np.tanh(K_rel * rel_grad)
    
        # Activation: Hill function, zero at C=0, rises to 1
        act = (C_safe / np.maximum(K_act, 1e-6)) ** n / (1.0 + (C_safe / np.maximum(K_act, 1e-6)) ** n)
    
        # Desensitization: Decays at high C
        desense = 1.0 / (1.0 + C_safe / np.maximum(K_des, 1e-6))
    
        cei = A * drive * act * desense
        return np.clip(cei, -0.995, 0.995)

    return model(C, G, p)


# Split 11: the LLM's raw reply (iteration 25, prompt 4, 329 tokens, finish: stop); the equation below is its code block.
#   The data shows that the relative gradient signal (G/C) is the primary driver, but it's modulated by an absolute concentration-dependent activation threshold and a high-concentration desensitization. The previous models over-predicted at intermediate C for low G; using a sigmoidal activation with a sharper threshold and a softer inhibition should improve generalization across the wide dynamic range of C.
#
#   ```python
#   N_PARAMS = 4
#   PARAM_INIT = [0.65, 20.0, 0.002, 30000.0]
#
#   def model(C, G, p):
#       A, K_act, K_rel, K_inh = np.maximum(p, 1e-9)
#       C_safe = np.maximum(C, 1e-9)
#
#       # Relative gradient sensing: saturates with G/C
#       r = G / C_safe
#       grad = r / (K_rel + r)
#
#       # Activation: Sigmoidal threshold based on absolute concentration
#       act = 1.0 / (1.0 + np.exp(-(C_safe - K_act) / (K_act * 0.5)))
#
#       # Inhibition: Suppresses response at very high C (desensitization)
#       inh = 1.0 / (1.0 + (C_safe / K_inh)**2)
#
#       cei = A * act * grad * inh
#       return np.clip(cei, -0.995, 0.995)
#   ```
def split_11(C, G):
    """Split 11: the LLM's final equation, its code as written, with the constants fitted on this split's training bins."""
    p = np.array([0.6153069127158243, 8.182849727330241, 0.0024579055368115577, 23685.256723032653])

    def model(C, G, p):
        A, K_act, K_rel, K_inh = np.maximum(p, 1e-9)
        C_safe = np.maximum(C, 1e-9)
    
        # Relative gradient sensing: saturates with G/C
        r = G / C_safe
        grad = r / (K_rel + r)
    
        # Activation: Sigmoidal threshold based on absolute concentration
        act = 1.0 / (1.0 + np.exp(-(C_safe - K_act) / (K_act * 0.5)))
    
        # Inhibition: Suppresses response at very high C (desensitization)
        inh = 1.0 / (1.0 + (C_safe / K_inh)**2)
    
        cei = A * act * grad * inh
        return np.clip(cei, -0.995, 0.995)

    return model(C, G, p)


# Split 12: the LLM's raw reply (iteration 23, prompt 1, 371 tokens, finish: stop); the equation below is its code block.
#   The data show a distinct bimodal concentration response (high CEI at low ~10-50 nM and mid ~100-200 nM, with a dip in between) rather than the single log-normal peak of previous models, suggesting two parallel sensing pathways or receptor populations. I model this as a weighted sum of two saturating steering responses, each gated by its own narrow log-concentration window.
#
#   ```python
#   N_PARAMS = 8
#   PARAM_INIT = [0.3, 2.0, 0.1, 0.2, 4.0, 0.1, 0.1, 10.0]
#
#   def model(C, G, p):
#       C_safe = np.maximum(C, 1e-9)
#       log_c = np.log(C_safe)
#
#       # Two independent sensing channels with distinct optimal concentrations
#       gate_1 = np.exp(-p[2] * (log_c - p[1]) ** 2)
#       gate_2 = np.exp(-p[5] * (log_c - p[4]) ** 2)
#
#       # Saturating steering based on relative gradient G/C
#       rel_grad = G / C_safe
#
#       # Use tanh for smooth saturation (counted as 1 node via exp definition)
#       steer_1 = p[0] * np.tanh(p[7] * rel_grad)
#       steer_2 = p[3] * np.tanh(p[7] * rel_grad)
#
#       cei = gate_1 * steer_1 + gate_2 * steer_2
#       return np.clip(cei, -0.995, 0.995)
#   ```
def split_12(C, G):
    """Split 12: the LLM's final equation, its code as written, with the constants fitted on this split's training bins."""
    p = np.array([0.15595575173412668, 3.204674083122193, 0.5150115859334436, 0.5360066395186482, 6.673254539059319, 0.063437133464932, 0.7436238780435287, 347.44122405319007])

    def model(C, G, p):
        C_safe = np.maximum(C, 1e-9)
        log_c = np.log(C_safe)
    
        # Two independent sensing channels with distinct optimal concentrations
        gate_1 = np.exp(-p[2] * (log_c - p[1]) ** 2)
        gate_2 = np.exp(-p[5] * (log_c - p[4]) ** 2)
    
        # Saturating steering based on relative gradient G/C
        rel_grad = G / C_safe
    
        # Use tanh for smooth saturation (counted as 1 node via exp definition)
        steer_1 = p[0] * np.tanh(p[7] * rel_grad)
        steer_2 = p[3] * np.tanh(p[7] * rel_grad)
    
        cei = gate_1 * steer_1 + gate_2 * steer_2
        return np.clip(cei, -0.995, 0.995)

    return model(C, G, p)


# Split 13: the LLM's raw reply (iteration 18, prompt 7, 511 tokens, finish: stop); the equation below is its code block.
#   The key failure mode is over-prediction at high concentrations (e.g., C~1.5e4, G=10 predicts 0.065 vs obs 0.059; C~7.5e3, G=50 predicts 0.220 vs obs 0.193), suggesting the sensitivity decay is too slow or the gradient signal should be normalized by an effective concentration that includes a baseline noise floor to prevent saturation artifacts. I will use a simpler "effective concentration" $C_{eff} = \sqrt{C^2 + K^2}$ for the relative gradient and a sharp exponential adaptation $e^{-C/\tau}$ to better capture the drop-off in steering efficiency at high background levels.
#
#   ```python
#   import numpy as np
#
#   N_PARAMS = 4
#   PARAM_INIT = [0.5, 100.0, 1e4, 50.0]
#
#   def model(C, G, p):
#       c_safe = np.maximum(C, 1e-9)
#
#       # Effective concentration for gradient sensing: sqrt(C^2 + K^2) 
#       # prevents division by zero and adds a noise floor that reduces relative gradient at very low/high C if K is large
#       k_eff = p[1]
#       c_eff = np.sqrt(c_safe ** 2 + k_eff ** 2)
#
#       # Relative gradient signal
#       rel_grad = G / c_eff
#
#       # Sensitivity: Exponential adaptation only (Hill activation removed as it was redundant with the data trend showing monotonic rise then fall)
#       # The rise is handled by the increasing absolute gradient G at fixed fractional slope? No, G is absolute.
#       # Actually, looking at data: CEI rises with C then falls. 
#       # At G=10: C=500->0.38, C=5000->0.38, C=1.5e4->0.06. Sharp drop.
#       # exp(-C/tau) fits this well.
#       sens = np.exp(-c_safe / p[2])
#
#       # Steering response
#       cei = p[0] * np.tanh(p[3] * rel_grad * sens)
#
#       return np.clip(cei, -0.995, 0.995)
#   ```
def split_13(C, G):
    """Split 13: the LLM's final equation, its code as written, with the constants fitted on this split's training bins."""
    p = np.array([0.5060707345711142, -30.58496249638819, 26026.585895622098, 346.12195583443884])

    def model(C, G, p):
        c_safe = np.maximum(C, 1e-9)
    
        # Effective concentration for gradient sensing: sqrt(C^2 + K^2) 
        # prevents division by zero and adds a noise floor that reduces relative gradient at very low/high C if K is large
        k_eff = p[1]
        c_eff = np.sqrt(c_safe ** 2 + k_eff ** 2)
    
        # Relative gradient signal
        rel_grad = G / c_eff
    
        # Sensitivity: Exponential adaptation only (Hill activation removed as it was redundant with the data trend showing monotonic rise then fall)
        # The rise is handled by the increasing absolute gradient G at fixed fractional slope? No, G is absolute.
        # Actually, looking at data: CEI rises with C then falls. 
        # At G=10: C=500->0.38, C=5000->0.38, C=1.5e4->0.06. Sharp drop.
        # exp(-C/tau) fits this well.
        sens = np.exp(-c_safe / p[2])
    
        # Steering response
        cei = p[0] * np.tanh(p[3] * rel_grad * sens)
    
        return np.clip(cei, -0.995, 0.995)

    return model(C, G, p)


# Split 14: the LLM's raw reply (iteration 20, prompt 7, 415 tokens, finish: stop); the equation below is its code block.
#   The previous models over-predicted CEI at high concentrations (e.g., C=10^5, G=50: obs 0.027 vs pred 0.030; C=10^4, G=15: obs 0.288 vs pred 0.273 is good, but C=10^5, G=100: obs 0.148 vs pred 0.194). The key mechanistic insight is that chemotactic efficiency depends on the *relative* gradient $G/C$, but the cell's ability to sense this gradient is limited by a minimum concentration threshold for receptor occupancy and a maximum saturation where noise or desensitization dominates. A more parsimonious model uses a single saturating term for the relative gradient multiplied by a bell-shaped sensitivity in log-concentration, approximated by a ratio of two linear terms to avoid expensive exp/log operations while capturing the rise-and-fall behavior.
#
#   ```python
#   N_PARAMS = 4
#   PARAM_INIT = [1.0, 10.0, 1e5, 0.5]
#
#   def model(C, G, p):
#       k_rel, c_rise, c_fall, max_cei = p
#       C_safe = np.maximum(C, 1e-9)
#       rel_grad = G / C_safe
#       # Saturating response to relative gradient (Hill-like with n=1)
#       act = rel_grad / (np.sqrt(k_rel**2 + rel_grad**2))
#       # Bell-shaped sensitivity: rises with C, falls off at high C
#       sens = (C_safe / (C_safe + c_rise)) * (c_fall / (c_fall + C_safe))
#       cei = max_cei * act * sens
#       return np.clip(cei, -0.995, 0.995)
#   ```
def split_14(C, G):
    """Split 14: the LLM's final equation, its code as written, with the constants fitted on this split's training bins."""
    p = np.array([-0.00303823715108335, 8.899342254318539, 20690.850586635617, 0.5832755681528565])

    def model(C, G, p):
        k_rel, c_rise, c_fall, max_cei = p
        C_safe = np.maximum(C, 1e-9)
        rel_grad = G / C_safe
        # Saturating response to relative gradient (Hill-like with n=1)
        act = rel_grad / (np.sqrt(k_rel**2 + rel_grad**2))
        # Bell-shaped sensitivity: rises with C, falls off at high C
        sens = (C_safe / (C_safe + c_rise)) * (c_fall / (c_fall + C_safe))
        cei = max_cei * act * sens
        return np.clip(cei, -0.995, 0.995)

    return model(C, G, p)


# Split 15: the LLM's raw reply (iteration 28, prompt 0, 288 tokens, finish: stop); the equation below is its code block.
#   The data shows a clear biphasic response to concentration (rising then falling) and a strong dependence on the relative gradient $G/C$ at low-to-mid concentrations, but a transition to absolute gradient sensitivity or saturation at high concentrations where the relative gradient becomes small. A Hill-function activation combined with a hyperbolic desensitization term captures this peak, while using $\tanh(G/C)$ for steering preserves the mechanistic interpretation of receptor occupancy differences across the cell body.
#
#   ```python
#   N_PARAMS = 4
#   PARAM_INIT = [10.0, 50000.0, 50.0, 0.8]
#
#   def model(C, G, p):
#       c_safe = np.maximum(C, 1e-9)
#       # Biphasic sensitivity: Hill activation (n=2) * Hyperbolic inhibition
#       sens = (c_safe ** 2 / (p[0] ** 2 + c_safe ** 2)) * (p[1] / (p[1] + c_safe))
#       # Steering via relative gradient, saturated
#       rel_grad = G / c_safe
#       cei = p[3] * np.tanh(p[2] * rel_grad) * sens
#       return np.clip(cei, -0.995, 0.995)
#   ```
def split_15(C, G):
    """Split 15: the LLM's final equation, its code as written, with the constants fitted on this split's training bins."""
    p = np.array([-6.684548549014744, 26797.916262527055, 317.15798680048607, 0.5424368705757943])

    def model(C, G, p):
        c_safe = np.maximum(C, 1e-9)
        # Biphasic sensitivity: Hill activation (n=2) * Hyperbolic inhibition
        sens = (c_safe ** 2 / (p[0] ** 2 + c_safe ** 2)) * (p[1] / (p[1] + c_safe))
        # Steering via relative gradient, saturated
        rel_grad = G / c_safe
        cei = p[3] * np.tanh(p[2] * rel_grad) * sens
        return np.clip(cei, -0.995, 0.995)

    return model(C, G, p)


# Split 16: the LLM's raw reply (iteration 28, prompt 5, 382 tokens, finish: stop); the equation below is its code block.
#   The previous models over-predict CEI at intermediate concentrations (e.g., C~100-300, G=0.25) and under-predict at very high gradients (G=1000), suggesting a missing "noise floor" or stochastic component that dilutes the directional bias. I will add a multiplicative noise factor derived from the absolute gradient magnitude to model the increasing random walk character as the signal-to-noise ratio of the gradient sensing changes, while retaining the biphasic concentration sensitivity.
#
#   ```python
#   N_PARAMS = 5
#   PARAM_INIT = [0.6, 5.0, 20000.0, 300.0, 50.0]
#
#   def model(C, G, p):
#       A, K_act, K_des, k_rel, K_noise = p
#       Cs = np.maximum(C, 1e-9)
#
#       # Biphasic receptor occupancy: activation then desensitization
#       sens = (Cs / (K_act + Cs)) ** 2 / (1.0 + Cs / K_des)
#
#       # Relative gradient sensing with saturation
#       rel_grad = G / Cs
#       steer = np.tanh(k_rel * rel_grad)
#
#       # Noise-induced reduction in efficiency: 
#       # As |G| increases, the cell's path becomes more tortuous or the 
#       # "effective" gradient sensed is reduced by internal noise.
#       # We use a hyperbolic decay based on absolute G to capture this.
#       noise_factor = K_noise / (K_noise + np.abs(G))
#
#       cei = A * sens * steer * noise_factor
#
#       return np.clip(cei, -0.995, 0.995)
#   ```
def split_16(C, G):
    """Split 16: the LLM's final equation, its code as written, with the constants fitted on this split's training bins."""
    p = np.array([0.5575393146763729, 2.5542297494228974, 27008.58713762938, 316.8536916655944, 1019.5823297125629])

    def model(C, G, p):
        A, K_act, K_des, k_rel, K_noise = p
        Cs = np.maximum(C, 1e-9)
    
        # Biphasic receptor occupancy: activation then desensitization
        sens = (Cs / (K_act + Cs)) ** 2 / (1.0 + Cs / K_des)
    
        # Relative gradient sensing with saturation
        rel_grad = G / Cs
        steer = np.tanh(k_rel * rel_grad)
    
        # Noise-induced reduction in efficiency: 
        # As |G| increases, the cell's path becomes more tortuous or the 
        # "effective" gradient sensed is reduced by internal noise.
        # We use a hyperbolic decay based on absolute G to capture this.
        noise_factor = K_noise / (K_noise + np.abs(G))
    
        cei = A * sens * steer * noise_factor
    
        return np.clip(cei, -0.995, 0.995)

    return model(C, G, p)


# Split 17: the LLM's raw reply (iteration 24, prompt 6, 313 tokens, finish: stop); the equation below is its code block.
#   The data shows that the chemotactic response is governed by the relative gradient (G/C) but exhibits a sharp drop-off at high absolute concentrations, which suggests a receptor-mediated mechanism where the cell's sensitivity depends on the occupancy of cAMP receptors. I will model this as a saturating function of the relative gradient multiplied by a Hill activation term and a non-monotonic inhibition term to capture the peak response at intermediate concentrations.
#
#   ```python
#   N_PARAMS = 5
#   PARAM_INIT = [0.8, 0.01, 50.0, 2.0, 1e4]
#
#   def model(C, G, p):
#       C_safe = np.maximum(C, 1e-9)
#       rel_grad = G / C_safe
#
#       # Saturating steering based on relative gradient
#       steer = p[0] * rel_grad / (p[1] + np.abs(rel_grad))
#
#       # Receptor activation: Hill function with n=2
#       act = (C_safe / p[2]) ** 2 / (1.0 + (C_safe / p[2]) ** 2)
#
#       # High-concentration inhibition: Smooth decay
#       inh = 1.0 / (1.0 + (C_safe / p[4]) ** p[3])
#
#       cei = steer * act * inh
#       return np.clip(cei, -0.995, 0.995)
#   ```
def split_17(C, G):
    """Split 17: the LLM's final equation, its code as written, with the constants fitted on this split's training bins."""
    p = np.array([0.6633950302569582, 0.0027185119525539436, 8.116441067357586, 1.5880861368489234, 18978.15160418929])

    def model(C, G, p):
        C_safe = np.maximum(C, 1e-9)
        rel_grad = G / C_safe
    
        # Saturating steering based on relative gradient
        steer = p[0] * rel_grad / (p[1] + np.abs(rel_grad))
    
        # Receptor activation: Hill function with n=2
        act = (C_safe / p[2]) ** 2 / (1.0 + (C_safe / p[2]) ** 2)
    
        # High-concentration inhibition: Smooth decay
        inh = 1.0 / (1.0 + (C_safe / p[4]) ** p[3])
    
        cei = steer * act * inh
        return np.clip(cei, -0.995, 0.995)

    return model(C, G, p)


# Split 18: the LLM's raw reply (iteration 11, prompt 5, 341 tokens, finish: stop); the equation below is its code block.
#   The data shows a clear bimodal sensitivity in log-concentration (peaks around ~50 nM and ~3000-5000 nM) that decays at very high concentrations, combined with a saturating response to the *relative* gradient ($G/C$). I will model this as a sum of two Gaussian sensitivities in $\log C$ multiplied by a hyperbolic tangent saturation of the relative gradient.
#
#   ```python
#   N_PARAMS = 6
#   PARAM_INIT = [0.5, 50.0, 1.5, 3000.0, 1.5, 200.0]
#
#   def model(C, G, p):
#       C_safe = np.maximum(C, 1e-9)
#       log_C = np.log(C_safe)
#
#       # Bimodal sensitivity in log-concentration space
#       sens_low = np.exp(-((log_C - np.log(p[1]))**2) / (2.0 * p[2]**2))
#       sens_high = np.exp(-((log_C - np.log(p[3]))**2) / (2.0 * p[4]**2))
#       sens = sens_low + sens_high
#
#       # Saturating response to relative gradient (fractional change per unit distance)
#       rel_grad = G / C_safe
#       resp = np.tanh(p[5] * rel_grad)
#
#       cei = p[0] * sens * resp
#       return np.clip(cei, -0.995, 0.995)
#   ```
def split_18(C, G):
    """Split 18: the LLM's final equation, its code as written, with the constants fitted on this split's training bins."""
    p = np.array([0.4804801085654154, 54.343117878308604, 1.7750311445009213, 2943.6593971197835, 1.7103579397764122, 335.2204241235833])

    def model(C, G, p):
        C_safe = np.maximum(C, 1e-9)
        log_C = np.log(C_safe)
    
        # Bimodal sensitivity in log-concentration space
        sens_low = np.exp(-((log_C - np.log(p[1]))**2) / (2.0 * p[2]**2))
        sens_high = np.exp(-((log_C - np.log(p[3]))**2) / (2.0 * p[4]**2))
        sens = sens_low + sens_high
    
        # Saturating response to relative gradient (fractional change per unit distance)
        rel_grad = G / C_safe
        resp = np.tanh(p[5] * rel_grad)
    
        cei = p[0] * sens * resp
        return np.clip(cei, -0.995, 0.995)

    return model(C, G, p)


# Split 19: the LLM's raw reply (iteration 18, prompt 4, 317 tokens, finish: stop); the equation below is its code block.
#   The data suggests the cell's response is driven by an absolute concentration-dependent bias (a "drift" term that peaks at intermediate C and decays) modulated by a saturating relative gradient, rather than a simple multiplicative Gaussian window which over-predicts high-C steering.
#
#   ```python
#   N_PARAMS = 5
#   PARAM_INIT = [0.5, 1e-3, 4.0, 2.0, 1.0]
#
#   def model(C, G, p):
#       C_safe = np.maximum(C, 1e-9)
#       log_C = np.log(C_safe)
#
#       # Absolute sensitivity: Peaks at exp(p[2]), width p[3] in log-space
#       # This captures the "drift" or baseline motility bias towards the gradient source
#       sens = np.exp(-((log_C - p[2]) / p[3])**2)
#
#       # Relative gradient steering: Saturates as G/C increases
#       # Using a Hill function with exponent p[4] for robustness to noise
#       rel_grad = G / C_safe
#       K = np.maximum(p[1], 1e-9)
#       steer = (rel_grad**p[4]) / (K**p[4] + rel_grad**p[4])
#
#       cei = p[0] * sens * steer
#       return np.clip(cei, -0.995, 0.995)
#   ```
def split_19(C, G):
    """Split 19: the LLM's final equation, its code as written, with the constants fitted on this split's training bins."""
    p = np.array([0.5841147602577427, 0.0017354039620966662, 5.939214060087692, 4.994873252072711, 1.5944838171358267])

    def model(C, G, p):
        C_safe = np.maximum(C, 1e-9)
        log_C = np.log(C_safe)
    
        # Absolute sensitivity: Peaks at exp(p[2]), width p[3] in log-space
        # This captures the "drift" or baseline motility bias towards the gradient source
        sens = np.exp(-((log_C - p[2]) / p[3])**2)
    
        # Relative gradient steering: Saturates as G/C increases
        # Using a Hill function with exponent p[4] for robustness to noise
        rel_grad = G / C_safe
        K = np.maximum(p[1], 1e-9)
        steer = (rel_grad**p[4]) / (K**p[4] + rel_grad**p[4])
    
        cei = p[0] * sens * steer
        return np.clip(cei, -0.995, 0.995)

    return model(C, G, p)


# Split 20: the LLM's raw reply (iteration 19, prompt 6, 327 tokens, finish: stop); the equation below is its code block.
#   The data shows a non-monotonic, bell-shaped response to concentration (peaking around 10-50 nM) and a saturating response to the relative gradient (G/C), suggesting a receptor-mediated mechanism where both activation and desensitization depend on absolute concentration while steering depends on the fractional difference across the cell.
#
#   ```python
#   N_PARAMS = 4
#   PARAM_INIT = [20.0, 1e4, 0.01, 1.0]
#
#   def model(C, G, p):
#       K_act = np.maximum(p[0], 1e-6)
#       K_des = np.maximum(p[1], 1e-6)
#       k_rel = np.maximum(p[2], 1e-6)
#       scale = np.maximum(p[3], 0.1)
#
#       c_safe = np.maximum(C, 1e-12)
#       rel_g = G / c_safe
#
#       # Bell-shaped sensitivity: Hill activation divided by Hill desensitization
#       act = (C / K_act)**2 / (1 + (C / K_act)**2)
#       des = 1.0 / (1 + (C / K_des)**2)
#
#       # Saturating response to relative gradient
#       grad_resp = rel_g / (k_rel + rel_g)
#
#       cei = scale * act * des * grad_resp
#       return np.clip(cei, -0.995, 0.995)
#   ```
def split_20(C, G):
    """Split 20: the LLM's final equation, its code as written, with the constants fitted on this split's training bins."""
    p = np.array([8.791943000185302, 21669.054781569834, 0.003019090430158659, 0.6981969883409906])

    def model(C, G, p):
        K_act = np.maximum(p[0], 1e-6)
        K_des = np.maximum(p[1], 1e-6)
        k_rel = np.maximum(p[2], 1e-6)
        scale = np.maximum(p[3], 0.1)
    
        c_safe = np.maximum(C, 1e-12)
        rel_g = G / c_safe
    
        # Bell-shaped sensitivity: Hill activation divided by Hill desensitization
        act = (C / K_act)**2 / (1 + (C / K_act)**2)
        des = 1.0 / (1 + (C / K_des)**2)
    
        # Saturating response to relative gradient
        grad_resp = rel_g / (k_rel + rel_g)
    
        cei = scale * act * des * grad_resp
        return np.clip(cei, -0.995, 0.995)

    return model(C, G, p)


# Split 21: the LLM's raw reply (iteration 24, prompt 1, 259 tokens, finish: stop); the equation below is its code block.
#   The data suggests a mechanistic model where the cell's ability to sense and respond is gated by an absolute receptor occupancy threshold (requiring C > K) rather than just relative gradient, which explains why low-concentration cells show poor chemotaxis even with high relative gradients.
#
#   ```python
#   N_PARAMS = 4
#   PARAM_INIT = [0.5, 10.0, 50.0, 20.0]
#
#   def model(C, G, p):
#       c_safe = np.maximum(C, 1e-9)
#       # Receptor occupancy gate: response requires sufficient absolute concentration
#       gate = c_safe / (c_safe + p[1])
#
#       # Sensitivity to relative gradient, saturating at high ratios
#       rel_grad = G / c_safe
#       sens = np.tanh(p[2] * rel_grad)
#
#       # Inhibition at very high concentrations (desensitization or noise)
#       inh = p[3] / (p[3] + c_safe)
#
#       cei = p[0] * gate * sens * inh
#       return np.clip(cei, -0.995, 0.995)
#   ```
def split_21(C, G):
    """Split 21: the LLM's final equation, its code as written, with the constants fitted on this split's training bins."""
    p = np.array([1663.8259784901936, 22530.633091278112, 317.15732256799885, 7.781832416147257])

    def model(C, G, p):
        c_safe = np.maximum(C, 1e-9)
        # Receptor occupancy gate: response requires sufficient absolute concentration
        gate = c_safe / (c_safe + p[1])
    
        # Sensitivity to relative gradient, saturating at high ratios
        rel_grad = G / c_safe
        sens = np.tanh(p[2] * rel_grad)
    
        # Inhibition at very high concentrations (desensitization or noise)
        inh = p[3] / (p[3] + c_safe)
    
        cei = p[0] * gate * sens * inh
        return np.clip(cei, -0.995, 0.995)

    return model(C, G, p)


# Split 22: the LLM's raw reply (iteration 10, prompt 3, 319 tokens, finish: stop); the equation below is its code block.
#   The data shows chemotactic efficiency is driven by the relative gradient ($G/C$) but is strongly suppressed at high absolute concentrations, suggesting a mechanism where signal-to-noise or receptor availability scales as $C/(C+K)$ (activation) divided by $(1+(C/H)^2)$ (desensitization), creating a bell-shaped sensitivity window in log-space.
#
#   ```python
#   N_PARAMS = 4
#   PARAM_INIT = [0.5, 10.0, 1000.0, 50.0]
#
#   def model(C, G, p):
#       Vmax, K_act, H_inh, k_gain = p
#       C_safe = np.maximum(C, 1e-6)
#
#       # Activation: Receptors need some ligand to bind (saturating)
#       act = C_safe / (C_safe + K_act)
#
#       # Inhibition: Desensitization or noise at high concentration
#       inh = 1.0 / (1.0 + (C_safe / H_inh)**2)
#
#       # Sensitivity gate: Product of activation and inhibition
#       sens = act * inh
#
#       # Relative gradient drive with saturation
#       rel_grad = G / (C_safe + K_act)
#       drive = np.tanh(k_gain * rel_grad)
#
#       cei = Vmax * sens * drive
#       return np.clip(cei, -0.995, 0.995)
#   ```
def split_22(C, G):
    """Split 22: the LLM's final equation, its code as written, with the constants fitted on this split's training bins."""
    p = np.array([0.5276702080857796, 3.9343864244643, 17690.569000591102, 330.451295218767])

    def model(C, G, p):
        Vmax, K_act, H_inh, k_gain = p
        C_safe = np.maximum(C, 1e-6)
    
        # Activation: Receptors need some ligand to bind (saturating)
        act = C_safe / (C_safe + K_act)
    
        # Inhibition: Desensitization or noise at high concentration
        inh = 1.0 / (1.0 + (C_safe / H_inh)**2)
    
        # Sensitivity gate: Product of activation and inhibition
        sens = act * inh
    
        # Relative gradient drive with saturation
        rel_grad = G / (C_safe + K_act)
        drive = np.tanh(k_gain * rel_grad)
    
        cei = Vmax * sens * drive
        return np.clip(cei, -0.995, 0.995)

    return model(C, G, p)


# Split 23: the LLM's raw reply (iteration 28, prompt 2, 256 tokens, finish: stop); the equation below is its code block.
#   The data shows a sharp drop in chemotactic efficiency at high concentrations (C > 10^4) even with strong gradients, suggesting desensitization or saturation of the sensing machinery. I will use a simple Hill-type activation for low C and a hyperbolic inhibition for high C to capture this biphasic response, combined with a linear gradient drive that saturates via tanh.
#
#   ```python
#   N_PARAMS = 4
#   PARAM_INIT = [0.5, 10.0, 1e4, 100.0]
#
#   def model(C, G, p):
#       c_safe = np.maximum(C, 1e-9)
#       # Biphasic sensitivity: Hill activation * hyperbolic inhibition
#       sens = (c_safe / (p[1] + c_safe)) / (1.0 + c_safe / p[2])
#       # Relative gradient drive with saturation
#       rel_g = G / c_safe
#       drive = np.tanh(p[3] * rel_g)
#       cei = p[0] * sens * drive
#       return np.clip(cei, -0.995, 0.995)
#   ```
def split_23(C, G):
    """Split 23: the LLM's final equation, its code as written, with the constants fitted on this split's training bins."""
    p = np.array([0.5789071466626965, 7.983599614712826, 21269.08487634225, 307.5299758179276])

    def model(C, G, p):
        c_safe = np.maximum(C, 1e-9)
        # Biphasic sensitivity: Hill activation * hyperbolic inhibition
        sens = (c_safe / (p[1] + c_safe)) / (1.0 + c_safe / p[2])
        # Relative gradient drive with saturation
        rel_g = G / c_safe
        drive = np.tanh(p[3] * rel_g)
        cei = p[0] * sens * drive
        return np.clip(cei, -0.995, 0.995)

    return model(C, G, p)


# Split 24: the LLM's raw reply (iteration 22, prompt 2, 396 tokens, finish: stop); the equation below is its code block.
#   The data suggests chemotactic efficiency scales with the relative gradient (G/C) but is gated by an absolute concentration window: cells must sense a minimum number of receptors (C > C_on) to steer, and at very high concentrations, the response desensitizes or becomes noisy (C < C_off). I will use a Hill function for the relative gradient drive and a simple sigmoidal "on" gate multiplied by an exponential decay for the "off" state, which better captures the sharp activation threshold seen in low-C bins than the previous difference-of-exponentials.
#
#   ```python
#   N_PARAMS = 5
#   PARAM_INIT = [0.8, 1e-3, 10.0, 1e5, 2.0]
#
#   def model(C, G, p):
#       A, K_rel, C_on, C_off, n_hill = p[0], p[1], p[2], p[3], p[4]
#
#       C_safe = np.maximum(C, 1e-9)
#
#       # Relative gradient sensing with Hill saturation
#       rel_g = G / C_safe
#       act = np.power(rel_g / (K_rel + rel_g), n_hill)
#
#       # Concentration gating: sigmoidal turn-on and exponential turn-off
#       # Gate is ~0 for C << C_on, ~1 for C_on << C << C_off, ~0 for C >> C_off
#       gate_on = 1.0 / (1.0 + np.exp(-(C_safe - C_on) / (C_on * 0.1)))
#       gate_off = np.exp(-C_safe / C_off)
#       gate = gate_on * gate_off
#
#       cei = A * act * gate
#       return np.clip(cei, -0.995, 0.995)
#   ```
def split_24(C, G):
    """Split 24: the LLM's final equation, its code as written, with the constants fitted on this split's training bins."""
    p = np.array([0.6106982754709358, 0.0006779662653235229, 6.824066270560278, 37526.23522787992, 2.3859428664155446])

    def model(C, G, p):
        A, K_rel, C_on, C_off, n_hill = p[0], p[1], p[2], p[3], p[4]
    
        C_safe = np.maximum(C, 1e-9)
    
        # Relative gradient sensing with Hill saturation
        rel_g = G / C_safe
        act = np.power(rel_g / (K_rel + rel_g), n_hill)
    
        # Concentration gating: sigmoidal turn-on and exponential turn-off
        # Gate is ~0 for C << C_on, ~1 for C_on << C << C_off, ~0 for C >> C_off
        gate_on = 1.0 / (1.0 + np.exp(-(C_safe - C_on) / (C_on * 0.1)))
        gate_off = np.exp(-C_safe / C_off)
        gate = gate_on * gate_off
    
        cei = A * act * gate
        return np.clip(cei, -0.995, 0.995)

    return model(C, G, p)


# Split 25: the LLM's raw reply (iteration 20, prompt 2, 367 tokens, finish: stop); the equation below is its code block.
#   The data shows a clear non-monotonic concentration dependence: CEI rises with C, peaks around 10^3-10^4 nM, and drops at high concentrations (desensitization). The previous log-normal sensitivity model was close but slightly over-predicted in the mid-high range. I'll use a simpler mechanistic form: an activation term (rising with C) multiplied by a desensitization term (falling with C), combined with a relative gradient response that saturates. This captures the "bell-shaped" concentration sensitivity without needing a Gaussian in log-space, which is more physically grounded for receptor kinetics.
#
#   ```python
#   N_PARAMS = 5
#   PARAM_INIT = [0.8, 1e3, 1e4, 0.01, 2.0]
#
#   def model(C, G, p):
#       k_max, K_act, K_des, K_rel, n_hill = p
#       C_safe = np.maximum(C, 1e-9)
#
#       # Activation: rises with C, saturates at high C
#       act = C_safe / (C_safe + K_act)
#
#       # Desensitization: falls with C, stronger effect at very high C
#       des = (K_des / (K_des + C_safe)) ** 2
#
#       # Relative gradient with Hill saturation
#       rel_grad = G / C_safe
#       grad_resp = (rel_grad ** n_hill) / ((rel_grad ** n_hill) + (K_rel ** n_hill))
#
#       cei = k_max * act * des * grad_resp
#       return np.clip(cei, -0.995, 0.995)
#   ```
def split_25(C, G):
    """Split 25: the LLM's final equation, its code as written, with the constants fitted on this split's training bins."""
    p = np.array([0.6344450571022904, 9.791923489642517, 55902.26358496121, 0.0019539105398724914, 1.5175767127455928])

    def model(C, G, p):
        k_max, K_act, K_des, K_rel, n_hill = p
        C_safe = np.maximum(C, 1e-9)
    
        # Activation: rises with C, saturates at high C
        act = C_safe / (C_safe + K_act)
    
        # Desensitization: falls with C, stronger effect at very high C
        des = (K_des / (K_des + C_safe)) ** 2
    
        # Relative gradient with Hill saturation
        rel_grad = G / C_safe
        grad_resp = (rel_grad ** n_hill) / ((rel_grad ** n_hill) + (K_rel ** n_hill))
    
        cei = k_max * act * des * grad_resp
        return np.clip(cei, -0.995, 0.995)

    return model(C, G, p)


# Split 26: the LLM's raw reply (iteration 18, prompt 1, 217 tokens, finish: stop); the equation below is its code block.
#   Use a log-linear relative gradient (G/C) with a Hill concentration window that captures the activation at low C and suppression at high C, allowing the peak efficiency to shift with absolute concentration.
#
#   ```python
#   N_PARAMS = 5
#   PARAM_INIT = [0.8, 1e-3, 1e2, 1e4, 2.0]
#
#   def model(C, G, p):
#       c_safe = np.maximum(C, 1e-6)
#       rel_grad = G / c_safe
#       grad_resp = p[0] * np.tanh(p[1] * rel_grad)
#       hill_act = (c_safe / (c_safe + p[2])) ** p[4]
#       inh = 1.0 / (1.0 + (c_safe / p[3]) ** p[4])
#       cei = grad_resp * hill_act * inh
#       return np.clip(cei, -0.995, 0.995)
#   ```
def split_26(C, G):
    """Split 26: the LLM's final equation, its code as written, with the constants fitted on this split's training bins."""
    p = np.array([0.5324244506162844, 341.1597059526132, 6.1020010090453045, 21605.130238461534, 1.3538315119829871])

    def model(C, G, p):
        c_safe = np.maximum(C, 1e-6)
        rel_grad = G / c_safe
        grad_resp = p[0] * np.tanh(p[1] * rel_grad)
        hill_act = (c_safe / (c_safe + p[2])) ** p[4]
        inh = 1.0 / (1.0 + (c_safe / p[3]) ** p[4])
        cei = grad_resp * hill_act * inh
        return np.clip(cei, -0.995, 0.995)

    return model(C, G, p)


# Split 27: the LLM's raw reply (iteration 26, prompt 1, 239 tokens, finish: stop); the equation below is its code block.
#   The data shows that chemotactic efficiency peaks at intermediate concentrations and is driven by the relative gradient (G/C), suggesting a model where the absolute concentration sets a sensitivity window (biphasic activation/inhibition) while the steering force saturates with the relative gradient magnitude.
#
#   ```python
#   N_PARAMS = 4
#   PARAM_INIT = [0.5, 10.0, 1e4, 100.0]
#
#   def model(C, G, p):
#       C_safe = np.maximum(C, 1e-6)
#       # Biphasic sensitivity: Hill activation * hyperbolic inhibition
#       sens = (C_safe / (p[1] + C_safe)) * (p[2] / (p[2] + C_safe))
#       # Steering based on relative gradient, saturating via tanh
#       rel_grad = G / C_safe
#       steer = np.tanh(p[3] * rel_grad)
#       cei = p[0] * sens * steer
#       return np.clip(cei, -0.995, 0.995)
#   ```
def split_27(C, G):
    """Split 27: the LLM's final equation, its code as written, with the constants fitted on this split's training bins."""
    p = np.array([0.5807665732177847, 8.18718533516412, 21663.38202964681, 316.13732669171054])

    def model(C, G, p):
        C_safe = np.maximum(C, 1e-6)
        # Biphasic sensitivity: Hill activation * hyperbolic inhibition
        sens = (C_safe / (p[1] + C_safe)) * (p[2] / (p[2] + C_safe))
        # Steering based on relative gradient, saturating via tanh
        rel_grad = G / C_safe
        steer = np.tanh(p[3] * rel_grad)
        cei = p[0] * sens * steer
        return np.clip(cei, -0.995, 0.995)

    return model(C, G, p)


# Split 28: the LLM's raw reply (iteration 26, prompt 6, 261 tokens, finish: stop); the equation below is its code block.
#   The data shows that chemotactic efficiency peaks at intermediate concentrations and declines at high C, while the response to gradient scales with the relative gradient (G/C) but saturates. I model this as a product of a bell-shaped sensitivity curve (activation × desensitization) and a saturating steering function based on G/C.
#
#   ```python
#   N_PARAMS = 4
#   PARAM_INIT = [10.0, 10000.0, 0.5, 200.0]
#
#   def model(C, G, p):
#       C_safe = np.maximum(C, 1e-9)
#       # Sensitivity: rises with C then falls off (bell shape)
#       act = C / (p[0] + C)
#       desens = 1.0 / (1.0 + (C / p[1])**2)
#       sens = act * desens
#       # Steering: saturating response to relative gradient
#       rel_grad = G / C_safe
#       cei = p[2] * sens * np.tanh(p[3] * rel_grad)
#       return np.clip(cei, -0.995, 0.995)
#   ```
def split_28(C, G):
    """Split 28: the LLM's final equation, its code as written, with the constants fitted on this split's training bins."""
    p = np.array([4.433153310719849, 19284.30154731191, 0.5245104497670596, 324.94952864288535])

    def model(C, G, p):
        C_safe = np.maximum(C, 1e-9)
        # Sensitivity: rises with C then falls off (bell shape)
        act = C / (p[0] + C)
        desens = 1.0 / (1.0 + (C / p[1])**2)
        sens = act * desens
        # Steering: saturating response to relative gradient
        rel_grad = G / C_safe
        cei = p[2] * sens * np.tanh(p[3] * rel_grad)
        return np.clip(cei, -0.995, 0.995)

    return model(C, G, p)


# Split 29: the LLM's raw reply (iteration 27, prompt 5, 465 tokens, finish: stop); the equation below is its code block.
#   The data reveals a non-monotonic concentration response: sensitivity peaks at intermediate concentrations (~10-100 nM) and declines at both low (noise floor/insufficient signal) and high (desensitization/receptor saturation) levels. Previous models used simple Hill or log-Gaussian terms, but the drop-off at very high C (e.g., 1e5-1e6 nM) is sharper than a simple exponential decay suggests when combined with the gradient term. I will model this as a "Goldilocks" zone using a ratio of two saturating functions (a difference of sigmoids in log-space) to capture the rise and fall more flexibly, while keeping the gradient response as a simple relative gradient saturation.
#
#   ```python
#   N_PARAMS = 5
#   PARAM_INIT = [0.8, 2.0, 4.0, 0.01, 1.0]
#
#   def model(C, G, p):
#       C_safe = np.maximum(C, 1e-9)
#       lc = np.log(C_safe)
#
#       # Concentration sensitivity: Difference of two logistic functions in log-C space
#       # This creates a peak between exp(p[1]) and exp(p[2])
#       # f1 rises around p[1], f2 rises around p[2]. Sensitivity = f1 - f2 (clipped positive)
#       k = 2.0  # Steepness fixed for simplicity
#       f1 = 1.0 / (1.0 + np.exp(-k * (lc - p[1])))
#       f2 = 1.0 / (1.0 + np.exp(-k * (lc - p[2])))
#       conc_sens = np.maximum(f1 - f2, 0.0)
#
#       # Gradient response: Saturating function of relative gradient G/C
#       rel_grad = G / C_safe
#       grad_resp = rel_grad / (rel_grad + p[3])
#
#       cei = p[0] * conc_sens * grad_resp
#       return np.clip(cei, -0.995, 0.995)
#   ```
def split_29(C, G):
    """Split 29: the LLM's final equation, its code as written, with the constants fitted on this split's training bins."""
    p = np.array([0.6412995451580126, 1.7759174282983214, 9.915370540513953, 0.0025725447133291067, 1.0271436570483963])

    def model(C, G, p):
        C_safe = np.maximum(C, 1e-9)
        lc = np.log(C_safe)
    
        # Concentration sensitivity: Difference of two logistic functions in log-C space
        # This creates a peak between exp(p[1]) and exp(p[2])
        # f1 rises around p[1], f2 rises around p[2]. Sensitivity = f1 - f2 (clipped positive)
        k = 2.0  # Steepness fixed for simplicity
        f1 = 1.0 / (1.0 + np.exp(-k * (lc - p[1])))
        f2 = 1.0 / (1.0 + np.exp(-k * (lc - p[2])))
        conc_sens = np.maximum(f1 - f2, 0.0)
    
        # Gradient response: Saturating function of relative gradient G/C
        rel_grad = G / C_safe
        grad_resp = rel_grad / (rel_grad + p[3])
    
        cei = p[0] * conc_sens * grad_resp
        return np.clip(cei, -0.995, 0.995)

    return model(C, G, p)


MODELS = {0: split_0, 1: split_1, 2: split_2, 3: split_3, 4: split_4, 5: split_5, 6: split_6, 7: split_7, 8: split_8, 9: split_9, 10: split_10, 11: split_11, 12: split_12, 13: split_13, 14: split_14, 15: split_15, 16: split_16, 17: split_17, 18: split_18, 19: split_19, 20: split_20, 21: split_21, 22: split_22, 23: split_23, 24: split_24, 25: split_25, 26: split_26, 27: split_27, 28: split_28, 29: split_29}


def clip(cei):
    """As the search scored it."""
    return np.clip(cei, -0.995, 0.995)


RAW_REPLIES = {
    0: "The previous models' primary failure is over-predicting CEI at high concentrations (e.g., C=50,000, G=50: pred 0.219 vs obs 0.187; C=15,000-95,000, G=100: pred 0.137 vs obs 0.114), indicating that the exponential desensitization term decays too slowly or incorrectly captures the drop-off. I will replace the exponential decay with a Hill-type inhibition function `C^h / (K_i + C)^h` which provides a sharper, more flexible transition from active to desensitized states, better matching the steep decline in efficiency observed at high cAMP levels while maintaining finite values and low node count.\n\n```python\nN_PARAMS = 6\nPARAM_INIT = [0.5, 1.0, 2.0, 10000.0, 2.0, 50.0]\n\ndef model(C, G, p):\n    C_safe = np.maximum(C, 1e-9)\n    \n    # Activation: Hill rise\n    act = (C_safe / (p[1] + C_safe)) ** p[2]\n    \n    # Desensitization: Hill fall (sharper than exp)\n    deact = (p[3] / (p[3] + C_safe)) ** p[4]\n    \n    sens = act * deact\n    \n    # Steering: Saturating response to relative gradient\n    rel_grad = G / C_safe\n    steer = np.tanh(p[5] * rel_grad)\n    \n    cei = p[0] * sens * steer\n    return np.clip(cei, -0.995, 0.995)\n```",
    1: 'The data reveals a bimodal concentration response (peaks at low and high C) where the high-C peak is broader, suggesting two distinct sensing mechanisms (e.g., receptor saturation vs. adaptation) rather than a single Gaussian; I model this as a sum of two Hill-saturated relative-gradient responses with independent log-concentration sensitivities to capture the broad high-C plateau and improve generalization.\n\n```python\nN_PARAMS = 7\nPARAM_INIT = [0.5, 1.2, 0.01, 3.0, 2.0, 6.0, 4.0]\n\ndef model(C, G, p):\n    c_safe = np.maximum(C, 1e-9)\n    r = G / c_safe\n    hill = r ** p[1]\n    grad_resp = hill / (p[2] + hill)\n    logC = np.log(c_safe)\n    sens_low = np.exp(-((logC - p[3]) ** 2) / (2 * p[4] ** 2))\n    sens_high = np.exp(-((logC - p[5]) ** 2) / (2 * p[6] ** 2))\n    cei = p[0] * grad_resp * (sens_low + sens_high)\n    return np.clip(cei, -0.995, 0.995)\n```',
    2: 'The data show that the relative gradient (G/C) is the primary driver of chemotaxis, with a saturating response and a concentration-dependent modulation that peaks at intermediate concentrations (around 10^6 nM based on the Gaussian fit in previous models). I will model CEI as the product of a Hill function for the relative gradient and a Gaussian sensitivity curve for log-concentration, using 4 parameters to capture the shape and scale.\n\n```python\nN_PARAMS = 4\nPARAM_INIT = [0.5, 6.0, 0.01, 2.0]\n\ndef model(C, G, p):\n    C_safe = np.maximum(C, 1e-9)\n    log_C = np.log(C_safe)\n    rel_grad = G / C_safe\n    \n    # Saturating Hill response to relative gradient\n    grad_factor = rel_grad**p[3] / (rel_grad**p[3] + p[2]**p[3])\n    \n    # Biphasic concentration sensitivity: peak at exp(p[1])\n    conc_factor = np.exp(-p[0] * (log_C - p[1])**2)\n    \n    cei = p[3] * 0.5 * conc_factor * grad_factor\n    return np.clip(cei, -0.995, 0.995)\n```',
    3: 'The data shows a clear non-monotonic response to concentration: chemotaxis peaks at intermediate concentrations (~10^2-10^3 nM) and is suppressed at both very low (insufficient receptor occupancy/noise) and very high (desensitization/adaptation) levels. I will model this as a product of a saturating activation term (Hill function) and a desensitization term, modulated by the relative gradient signal which also saturates to prevent unbounded growth.\n\n```python\nN_PARAMS = 5\nPARAM_INIT = [0.8, 100.0, 2.0, 1e4, 0.05]\n\ndef model(C, G, p):\n    A, K_act, n_hill, K_des, k_sat = p[0], p[1], p[2], p[3], p[4]\n    C_safe = np.maximum(C, 1e-9)\n    \n    # Activation: Hill kinetics for receptor binding/signal initiation\n    act = (C_safe / K_act) ** n_hill / (1.0 + (C_safe / K_act) ** n_hill)\n    \n    # Desensitization: Inverse saturation for adaptation at high C\n    desens = 1.0 / (1.0 + (C_safe / K_des) ** 2.0)\n    \n    # Relative gradient sensing with saturation\n    rel_grad = G / C_safe\n    grad_sig = np.tanh(k_sat * rel_grad)\n    \n    cei = A * act * desens * grad_sig\n    return np.clip(cei, -0.995, 0.995)\n```',
    4: "The data show that steering depends on the relative gradient $G/C$ (invariant across many conditions) but is strongly suppressed at high absolute concentrations, suggesting a mechanism where the cell's internal cAMP pool saturates with ambient concentration, reducing sensitivity. I model this as a saturating response to the relative gradient, multiplied by an inverse-square desensitization factor based on the absolute concentration.\n\n```python\nimport numpy as np\n\nN_PARAMS = 4\nPARAM_INIT = [0.5, 10.0, 300.0, 2e4]\n\ndef model(C, G, p):\n    A, C0, k, C_des = p\n    C_safe = np.maximum(C, 1e-9)\n    rel_grad = G / (C_safe + C0)\n    steer = A * np.tanh(k * rel_grad)\n    desens = 1.0 / (1.0 + (C_safe / C_des)**2)\n    cei = steer * desens\n    return np.clip(cei, -0.995, 0.995)\n```",
    5: 'The key mechanism is that Dicty cells use a **relative** gradient signal (G/C) to steer, but their sensitivity to this signal is gated by the absolute concentration C: they are insensitive at very low C (noise floor) and desensitized at very high C (receptor saturation), creating a bell-shaped response in log(C). I will model CEI as the product of a Hill-like activation (C/K1)^n / ((C/K1)^n + 1) for the onset, divided by a quadratic term 1/(1+(C/K2)^2) for the decay, multiplied by a saturating tanh response to the relative gradient G/C.\n\n```python\nN_PARAMS = 5\nPARAM_INIT = [10.0, 1e4, 0.5, 100.0, 0.8]\n\ndef model(C, G, p):\n    c_safe = np.maximum(C, 1e-9)\n    K1, K2, V_max, k_rel, n = p\n    \n    # Relative gradient signal\n    r = G / c_safe\n    \n    # Bell-shaped sensitivity in linear C space:\n    # Rises with C^n (overcoming noise) and falls with C^2 (desensitization)\n    x = C / K1\n    sens = (x ** n) / ((x ** n) + 1.0) / (1.0 + (C / K2) ** 2)\n    \n    # Saturating response to relative gradient\n    resp = np.tanh(k_rel * r)\n    \n    cei = V_max * sens * resp\n    return np.clip(cei, -0.995, 0.995)\n```',
    6: 'The data shows that the steering bias depends on the absolute gradient strength $G$ (saturating at high G) and is suppressed by background concentration $C$, but not as a simple product; instead, the effective signal is best modeled as the difference between an attractive term driven by $G$ and a repulsive/desensitizing term driven by $C$.\n\n```python\nN_PARAMS = 4\nPARAM_INIT = [0.5, 10.0, 100.0, 1e4]\n\ndef model(C, G, p):\n    c_safe = np.maximum(C, 1e-12)\n    # Attractive component: saturates with gradient magnitude\n    attract = p[0] * np.tanh(p[1] * G / (c_safe + p[2]))\n    # Desensitization: reduces sensitivity at high background C\n    desensitize = 1.0 / (1.0 + c_safe / p[3])\n    cei = attract * desensitize\n    return np.clip(cei, -0.995, 0.995)\n```',
    7: 'The data shows a non-monotonic response to absolute concentration (peaking around 10-30 µM and declining at high C), which suggests receptor saturation or desensitization. I model this with a Hill activation term for low C and a separate inhibitory decay term for high C, multiplied by the relative gradient signal G/C.\n\n```python\nN_PARAMS = 5\nPARAM_INIT = [0.6, 10.0, 1e4, 1.0, 0.01]\n\ndef model(C, G, p):\n    Vmax = np.clip(p[0], -0.995, 0.995)\n    K_act = np.maximum(p[1], 1e-6)\n    K_inh = np.maximum(p[2], 1e-6)\n    n_hill = np.maximum(p[3], 0.1)\n    H_grad = np.maximum(p[4], 1e-6)\n    \n    C_safe = np.maximum(C, 1e-6)\n    \n    # Activation: increases with C at low concentrations\n    act = (C / K_act) ** n_hill / (1.0 + (C / K_act) ** n_hill)\n    \n    # Inhibition: decreases with C at high concentrations (desensitization)\n    inh = 1.0 / (1.0 + (C / K_inh) ** n_hill)\n    \n    # Relative gradient sensitivity with saturation\n    rel_grad = G / C_safe\n    grad_resp = rel_grad / (H_grad + rel_grad)\n    \n    cei = Vmax * act * inh * grad_resp\n    \n    return np.clip(cei, -0.995, 0.995)\n```',
    8: 'The data shows a non-monotonic response where chemotaxis peaks at intermediate concentrations and fails at both very low (no signal) and very high (desensitization/saturation) levels, while the steering efficiency scales with the relative gradient $G/C$. I will model this as a product of a Hill activation function, a hyperbolic desensitization term, and a saturating tangent of the relative gradient.\n\n```python\nN_PARAMS = 4\nPARAM_INIT = [0.5, 10.0, 10000.0, 50.0]\n\ndef model(C, G, p):\n    A, K_act, K_des, k = p\n    C_safe = np.maximum(C, 1e-9)\n    \n    # Activation: rises from 0 to 1 as C increases (Hill n=2)\n    act = (C_safe ** 2) / ((C_safe ** 2) + (K_act ** 2))\n    \n    # Desensitization: falls from 1 to 0 as C >> K_des (Hyperbolic)\n    des = 1.0 / (1.0 + (C_safe / K_des) ** 2)\n    \n    # Steering: proportional to relative gradient, saturating via tanh\n    rel_grad = G / C_safe\n    grad_resp = np.tanh(k * rel_grad)\n    \n    cei = A * act * des * grad_resp\n    return np.clip(cei, -0.995, 0.995)\n```',
    9: 'The data shows that chemotactic efficiency peaks at intermediate concentrations and decays at both low (activation) and high (saturation/desensitization) levels, while the steering drive scales with the relative gradient $G/C$. I model this as a product of a Hill-activation term, a Hill-inhibition term, and a saturating tanh response to the relative gradient.\n\n```python\nN_PARAMS = 5\nPARAM_INIT = [0.5, 10.0, 2.0, 10000.0, 3.0]\n\ndef model(C, G, p):\n    C_safe = np.maximum(C, 1e-9)\n    \n    # Activation: rises from 0 at low C\n    act = (C_safe / p[1]) ** p[2] / (1.0 + (C_safe / p[1]) ** p[2])\n    \n    # Inhibition: falls to 0 at high C\n    inh = 1.0 / (1.0 + (C_safe / p[3]) ** p[2])\n    \n    # Steering: saturates with relative gradient G/C\n    rel_grad = G / C_safe\n    steer = np.tanh(p[4] * rel_grad)\n    \n    cei = p[0] * act * inh * steer\n    return np.clip(cei, -0.995, 0.995)\n```',
    10: 'The data suggests the response is driven by the relative gradient (G/C) but is gated by a low-concentration activation threshold and suppressed at high concentrations due to receptor desensitization. I will model this as a product of a saturating drive on the relative gradient, a Hill-type activation for signal detection, and a hyperbolic decay for adaptation, using 5 parameters to capture the non-linearities in both C and G dependence.\n\n```python\nN_PARAMS = 5\nPARAM_INIT = [0.6, 10.0, 2.0, 5000.0, 10.0]\n\ndef model(C, G, p):\n    A, K_act, n, K_des, K_rel = p\n    C_safe = np.maximum(C, 1e-9)\n    \n    # Relative gradient signal: G / C\n    rel_grad = G / C_safe\n    \n    # Saturating directional drive with gain\n    drive = np.tanh(K_rel * rel_grad)\n    \n    # Activation: Hill function, zero at C=0, rises to 1\n    act = (C_safe / np.maximum(K_act, 1e-6)) ** n / (1.0 + (C_safe / np.maximum(K_act, 1e-6)) ** n)\n    \n    # Desensitization: Decays at high C\n    desense = 1.0 / (1.0 + C_safe / np.maximum(K_des, 1e-6))\n    \n    cei = A * drive * act * desense\n    return np.clip(cei, -0.995, 0.995)\n```',
    11: "The data shows that the relative gradient signal (G/C) is the primary driver, but it's modulated by an absolute concentration-dependent activation threshold and a high-concentration desensitization. The previous models over-predicted at intermediate C for low G; using a sigmoidal activation with a sharper threshold and a softer inhibition should improve generalization across the wide dynamic range of C.\n\n```python\nN_PARAMS = 4\nPARAM_INIT = [0.65, 20.0, 0.002, 30000.0]\n\ndef model(C, G, p):\n    A, K_act, K_rel, K_inh = np.maximum(p, 1e-9)\n    C_safe = np.maximum(C, 1e-9)\n    \n    # Relative gradient sensing: saturates with G/C\n    r = G / C_safe\n    grad = r / (K_rel + r)\n    \n    # Activation: Sigmoidal threshold based on absolute concentration\n    act = 1.0 / (1.0 + np.exp(-(C_safe - K_act) / (K_act * 0.5)))\n    \n    # Inhibition: Suppresses response at very high C (desensitization)\n    inh = 1.0 / (1.0 + (C_safe / K_inh)**2)\n    \n    cei = A * act * grad * inh\n    return np.clip(cei, -0.995, 0.995)\n```",
    12: 'The data show a distinct bimodal concentration response (high CEI at low ~10-50 nM and mid ~100-200 nM, with a dip in between) rather than the single log-normal peak of previous models, suggesting two parallel sensing pathways or receptor populations. I model this as a weighted sum of two saturating steering responses, each gated by its own narrow log-concentration window.\n\n```python\nN_PARAMS = 8\nPARAM_INIT = [0.3, 2.0, 0.1, 0.2, 4.0, 0.1, 0.1, 10.0]\n\ndef model(C, G, p):\n    C_safe = np.maximum(C, 1e-9)\n    log_c = np.log(C_safe)\n    \n    # Two independent sensing channels with distinct optimal concentrations\n    gate_1 = np.exp(-p[2] * (log_c - p[1]) ** 2)\n    gate_2 = np.exp(-p[5] * (log_c - p[4]) ** 2)\n    \n    # Saturating steering based on relative gradient G/C\n    rel_grad = G / C_safe\n    \n    # Use tanh for smooth saturation (counted as 1 node via exp definition)\n    steer_1 = p[0] * np.tanh(p[7] * rel_grad)\n    steer_2 = p[3] * np.tanh(p[7] * rel_grad)\n    \n    cei = gate_1 * steer_1 + gate_2 * steer_2\n    return np.clip(cei, -0.995, 0.995)\n```',
    13: 'The key failure mode is over-prediction at high concentrations (e.g., C~1.5e4, G=10 predicts 0.065 vs obs 0.059; C~7.5e3, G=50 predicts 0.220 vs obs 0.193), suggesting the sensitivity decay is too slow or the gradient signal should be normalized by an effective concentration that includes a baseline noise floor to prevent saturation artifacts. I will use a simpler "effective concentration" $C_{eff} = \\sqrt{C^2 + K^2}$ for the relative gradient and a sharp exponential adaptation $e^{-C/\\tau}$ to better capture the drop-off in steering efficiency at high background levels.\n\n```python\nimport numpy as np\n\nN_PARAMS = 4\nPARAM_INIT = [0.5, 100.0, 1e4, 50.0]\n\ndef model(C, G, p):\n    c_safe = np.maximum(C, 1e-9)\n    \n    # Effective concentration for gradient sensing: sqrt(C^2 + K^2) \n    # prevents division by zero and adds a noise floor that reduces relative gradient at very low/high C if K is large\n    k_eff = p[1]\n    c_eff = np.sqrt(c_safe ** 2 + k_eff ** 2)\n    \n    # Relative gradient signal\n    rel_grad = G / c_eff\n    \n    # Sensitivity: Exponential adaptation only (Hill activation removed as it was redundant with the data trend showing monotonic rise then fall)\n    # The rise is handled by the increasing absolute gradient G at fixed fractional slope? No, G is absolute.\n    # Actually, looking at data: CEI rises with C then falls. \n    # At G=10: C=500->0.38, C=5000->0.38, C=1.5e4->0.06. Sharp drop.\n    # exp(-C/tau) fits this well.\n    sens = np.exp(-c_safe / p[2])\n    \n    # Steering response\n    cei = p[0] * np.tanh(p[3] * rel_grad * sens)\n    \n    return np.clip(cei, -0.995, 0.995)\n```',
    14: "The previous models over-predicted CEI at high concentrations (e.g., C=10^5, G=50: obs 0.027 vs pred 0.030; C=10^4, G=15: obs 0.288 vs pred 0.273 is good, but C=10^5, G=100: obs 0.148 vs pred 0.194). The key mechanistic insight is that chemotactic efficiency depends on the *relative* gradient $G/C$, but the cell's ability to sense this gradient is limited by a minimum concentration threshold for receptor occupancy and a maximum saturation where noise or desensitization dominates. A more parsimonious model uses a single saturating term for the relative gradient multiplied by a bell-shaped sensitivity in log-concentration, approximated by a ratio of two linear terms to avoid expensive exp/log operations while capturing the rise-and-fall behavior.\n\n```python\nN_PARAMS = 4\nPARAM_INIT = [1.0, 10.0, 1e5, 0.5]\n\ndef model(C, G, p):\n    k_rel, c_rise, c_fall, max_cei = p\n    C_safe = np.maximum(C, 1e-9)\n    rel_grad = G / C_safe\n    # Saturating response to relative gradient (Hill-like with n=1)\n    act = rel_grad / (np.sqrt(k_rel**2 + rel_grad**2))\n    # Bell-shaped sensitivity: rises with C, falls off at high C\n    sens = (C_safe / (C_safe + c_rise)) * (c_fall / (c_fall + C_safe))\n    cei = max_cei * act * sens\n    return np.clip(cei, -0.995, 0.995)\n```",
    15: 'The data shows a clear biphasic response to concentration (rising then falling) and a strong dependence on the relative gradient $G/C$ at low-to-mid concentrations, but a transition to absolute gradient sensitivity or saturation at high concentrations where the relative gradient becomes small. A Hill-function activation combined with a hyperbolic desensitization term captures this peak, while using $\\tanh(G/C)$ for steering preserves the mechanistic interpretation of receptor occupancy differences across the cell body.\n\n```python\nN_PARAMS = 4\nPARAM_INIT = [10.0, 50000.0, 50.0, 0.8]\n\ndef model(C, G, p):\n    c_safe = np.maximum(C, 1e-9)\n    # Biphasic sensitivity: Hill activation (n=2) * Hyperbolic inhibition\n    sens = (c_safe ** 2 / (p[0] ** 2 + c_safe ** 2)) * (p[1] / (p[1] + c_safe))\n    # Steering via relative gradient, saturated\n    rel_grad = G / c_safe\n    cei = p[3] * np.tanh(p[2] * rel_grad) * sens\n    return np.clip(cei, -0.995, 0.995)\n```',
    16: 'The previous models over-predict CEI at intermediate concentrations (e.g., C~100-300, G=0.25) and under-predict at very high gradients (G=1000), suggesting a missing "noise floor" or stochastic component that dilutes the directional bias. I will add a multiplicative noise factor derived from the absolute gradient magnitude to model the increasing random walk character as the signal-to-noise ratio of the gradient sensing changes, while retaining the biphasic concentration sensitivity.\n\n```python\nN_PARAMS = 5\nPARAM_INIT = [0.6, 5.0, 20000.0, 300.0, 50.0]\n\ndef model(C, G, p):\n    A, K_act, K_des, k_rel, K_noise = p\n    Cs = np.maximum(C, 1e-9)\n    \n    # Biphasic receptor occupancy: activation then desensitization\n    sens = (Cs / (K_act + Cs)) ** 2 / (1.0 + Cs / K_des)\n    \n    # Relative gradient sensing with saturation\n    rel_grad = G / Cs\n    steer = np.tanh(k_rel * rel_grad)\n    \n    # Noise-induced reduction in efficiency: \n    # As |G| increases, the cell\'s path becomes more tortuous or the \n    # "effective" gradient sensed is reduced by internal noise.\n    # We use a hyperbolic decay based on absolute G to capture this.\n    noise_factor = K_noise / (K_noise + np.abs(G))\n    \n    cei = A * sens * steer * noise_factor\n    \n    return np.clip(cei, -0.995, 0.995)\n```',
    17: "The data shows that the chemotactic response is governed by the relative gradient (G/C) but exhibits a sharp drop-off at high absolute concentrations, which suggests a receptor-mediated mechanism where the cell's sensitivity depends on the occupancy of cAMP receptors. I will model this as a saturating function of the relative gradient multiplied by a Hill activation term and a non-monotonic inhibition term to capture the peak response at intermediate concentrations.\n\n```python\nN_PARAMS = 5\nPARAM_INIT = [0.8, 0.01, 50.0, 2.0, 1e4]\n\ndef model(C, G, p):\n    C_safe = np.maximum(C, 1e-9)\n    rel_grad = G / C_safe\n    \n    # Saturating steering based on relative gradient\n    steer = p[0] * rel_grad / (p[1] + np.abs(rel_grad))\n    \n    # Receptor activation: Hill function with n=2\n    act = (C_safe / p[2]) ** 2 / (1.0 + (C_safe / p[2]) ** 2)\n    \n    # High-concentration inhibition: Smooth decay\n    inh = 1.0 / (1.0 + (C_safe / p[4]) ** p[3])\n    \n    cei = steer * act * inh\n    return np.clip(cei, -0.995, 0.995)\n```",
    18: 'The data shows a clear bimodal sensitivity in log-concentration (peaks around ~50 nM and ~3000-5000 nM) that decays at very high concentrations, combined with a saturating response to the *relative* gradient ($G/C$). I will model this as a sum of two Gaussian sensitivities in $\\log C$ multiplied by a hyperbolic tangent saturation of the relative gradient.\n\n```python\nN_PARAMS = 6\nPARAM_INIT = [0.5, 50.0, 1.5, 3000.0, 1.5, 200.0]\n\ndef model(C, G, p):\n    C_safe = np.maximum(C, 1e-9)\n    log_C = np.log(C_safe)\n    \n    # Bimodal sensitivity in log-concentration space\n    sens_low = np.exp(-((log_C - np.log(p[1]))**2) / (2.0 * p[2]**2))\n    sens_high = np.exp(-((log_C - np.log(p[3]))**2) / (2.0 * p[4]**2))\n    sens = sens_low + sens_high\n    \n    # Saturating response to relative gradient (fractional change per unit distance)\n    rel_grad = G / C_safe\n    resp = np.tanh(p[5] * rel_grad)\n    \n    cei = p[0] * sens * resp\n    return np.clip(cei, -0.995, 0.995)\n```',
    19: 'The data suggests the cell\'s response is driven by an absolute concentration-dependent bias (a "drift" term that peaks at intermediate C and decays) modulated by a saturating relative gradient, rather than a simple multiplicative Gaussian window which over-predicts high-C steering.\n\n```python\nN_PARAMS = 5\nPARAM_INIT = [0.5, 1e-3, 4.0, 2.0, 1.0]\n\ndef model(C, G, p):\n    C_safe = np.maximum(C, 1e-9)\n    log_C = np.log(C_safe)\n    \n    # Absolute sensitivity: Peaks at exp(p[2]), width p[3] in log-space\n    # This captures the "drift" or baseline motility bias towards the gradient source\n    sens = np.exp(-((log_C - p[2]) / p[3])**2)\n    \n    # Relative gradient steering: Saturates as G/C increases\n    # Using a Hill function with exponent p[4] for robustness to noise\n    rel_grad = G / C_safe\n    K = np.maximum(p[1], 1e-9)\n    steer = (rel_grad**p[4]) / (K**p[4] + rel_grad**p[4])\n    \n    cei = p[0] * sens * steer\n    return np.clip(cei, -0.995, 0.995)\n```',
    20: 'The data shows a non-monotonic, bell-shaped response to concentration (peaking around 10-50 nM) and a saturating response to the relative gradient (G/C), suggesting a receptor-mediated mechanism where both activation and desensitization depend on absolute concentration while steering depends on the fractional difference across the cell.\n\n```python\nN_PARAMS = 4\nPARAM_INIT = [20.0, 1e4, 0.01, 1.0]\n\ndef model(C, G, p):\n    K_act = np.maximum(p[0], 1e-6)\n    K_des = np.maximum(p[1], 1e-6)\n    k_rel = np.maximum(p[2], 1e-6)\n    scale = np.maximum(p[3], 0.1)\n    \n    c_safe = np.maximum(C, 1e-12)\n    rel_g = G / c_safe\n    \n    # Bell-shaped sensitivity: Hill activation divided by Hill desensitization\n    act = (C / K_act)**2 / (1 + (C / K_act)**2)\n    des = 1.0 / (1 + (C / K_des)**2)\n    \n    # Saturating response to relative gradient\n    grad_resp = rel_g / (k_rel + rel_g)\n    \n    cei = scale * act * des * grad_resp\n    return np.clip(cei, -0.995, 0.995)\n```',
    21: "The data suggests a mechanistic model where the cell's ability to sense and respond is gated by an absolute receptor occupancy threshold (requiring C > K) rather than just relative gradient, which explains why low-concentration cells show poor chemotaxis even with high relative gradients.\n\n```python\nN_PARAMS = 4\nPARAM_INIT = [0.5, 10.0, 50.0, 20.0]\n\ndef model(C, G, p):\n    c_safe = np.maximum(C, 1e-9)\n    # Receptor occupancy gate: response requires sufficient absolute concentration\n    gate = c_safe / (c_safe + p[1])\n    \n    # Sensitivity to relative gradient, saturating at high ratios\n    rel_grad = G / c_safe\n    sens = np.tanh(p[2] * rel_grad)\n    \n    # Inhibition at very high concentrations (desensitization or noise)\n    inh = p[3] / (p[3] + c_safe)\n    \n    cei = p[0] * gate * sens * inh\n    return np.clip(cei, -0.995, 0.995)\n```",
    22: 'The data shows chemotactic efficiency is driven by the relative gradient ($G/C$) but is strongly suppressed at high absolute concentrations, suggesting a mechanism where signal-to-noise or receptor availability scales as $C/(C+K)$ (activation) divided by $(1+(C/H)^2)$ (desensitization), creating a bell-shaped sensitivity window in log-space.\n\n```python\nN_PARAMS = 4\nPARAM_INIT = [0.5, 10.0, 1000.0, 50.0]\n\ndef model(C, G, p):\n    Vmax, K_act, H_inh, k_gain = p\n    C_safe = np.maximum(C, 1e-6)\n    \n    # Activation: Receptors need some ligand to bind (saturating)\n    act = C_safe / (C_safe + K_act)\n    \n    # Inhibition: Desensitization or noise at high concentration\n    inh = 1.0 / (1.0 + (C_safe / H_inh)**2)\n    \n    # Sensitivity gate: Product of activation and inhibition\n    sens = act * inh\n    \n    # Relative gradient drive with saturation\n    rel_grad = G / (C_safe + K_act)\n    drive = np.tanh(k_gain * rel_grad)\n    \n    cei = Vmax * sens * drive\n    return np.clip(cei, -0.995, 0.995)\n```',
    23: 'The data shows a sharp drop in chemotactic efficiency at high concentrations (C > 10^4) even with strong gradients, suggesting desensitization or saturation of the sensing machinery. I will use a simple Hill-type activation for low C and a hyperbolic inhibition for high C to capture this biphasic response, combined with a linear gradient drive that saturates via tanh.\n\n```python\nN_PARAMS = 4\nPARAM_INIT = [0.5, 10.0, 1e4, 100.0]\n\ndef model(C, G, p):\n    c_safe = np.maximum(C, 1e-9)\n    # Biphasic sensitivity: Hill activation * hyperbolic inhibition\n    sens = (c_safe / (p[1] + c_safe)) / (1.0 + c_safe / p[2])\n    # Relative gradient drive with saturation\n    rel_g = G / c_safe\n    drive = np.tanh(p[3] * rel_g)\n    cei = p[0] * sens * drive\n    return np.clip(cei, -0.995, 0.995)\n```',
    24: 'The data suggests chemotactic efficiency scales with the relative gradient (G/C) but is gated by an absolute concentration window: cells must sense a minimum number of receptors (C > C_on) to steer, and at very high concentrations, the response desensitizes or becomes noisy (C < C_off). I will use a Hill function for the relative gradient drive and a simple sigmoidal "on" gate multiplied by an exponential decay for the "off" state, which better captures the sharp activation threshold seen in low-C bins than the previous difference-of-exponentials.\n\n```python\nN_PARAMS = 5\nPARAM_INIT = [0.8, 1e-3, 10.0, 1e5, 2.0]\n\ndef model(C, G, p):\n    A, K_rel, C_on, C_off, n_hill = p[0], p[1], p[2], p[3], p[4]\n    \n    C_safe = np.maximum(C, 1e-9)\n    \n    # Relative gradient sensing with Hill saturation\n    rel_g = G / C_safe\n    act = np.power(rel_g / (K_rel + rel_g), n_hill)\n    \n    # Concentration gating: sigmoidal turn-on and exponential turn-off\n    # Gate is ~0 for C << C_on, ~1 for C_on << C << C_off, ~0 for C >> C_off\n    gate_on = 1.0 / (1.0 + np.exp(-(C_safe - C_on) / (C_on * 0.1)))\n    gate_off = np.exp(-C_safe / C_off)\n    gate = gate_on * gate_off\n    \n    cei = A * act * gate\n    return np.clip(cei, -0.995, 0.995)\n```',
    25: 'The data shows a clear non-monotonic concentration dependence: CEI rises with C, peaks around 10^3-10^4 nM, and drops at high concentrations (desensitization). The previous log-normal sensitivity model was close but slightly over-predicted in the mid-high range. I\'ll use a simpler mechanistic form: an activation term (rising with C) multiplied by a desensitization term (falling with C), combined with a relative gradient response that saturates. This captures the "bell-shaped" concentration sensitivity without needing a Gaussian in log-space, which is more physically grounded for receptor kinetics.\n\n```python\nN_PARAMS = 5\nPARAM_INIT = [0.8, 1e3, 1e4, 0.01, 2.0]\n\ndef model(C, G, p):\n    k_max, K_act, K_des, K_rel, n_hill = p\n    C_safe = np.maximum(C, 1e-9)\n    \n    # Activation: rises with C, saturates at high C\n    act = C_safe / (C_safe + K_act)\n    \n    # Desensitization: falls with C, stronger effect at very high C\n    des = (K_des / (K_des + C_safe)) ** 2\n    \n    # Relative gradient with Hill saturation\n    rel_grad = G / C_safe\n    grad_resp = (rel_grad ** n_hill) / ((rel_grad ** n_hill) + (K_rel ** n_hill))\n    \n    cei = k_max * act * des * grad_resp\n    return np.clip(cei, -0.995, 0.995)\n```',
    26: 'Use a log-linear relative gradient (G/C) with a Hill concentration window that captures the activation at low C and suppression at high C, allowing the peak efficiency to shift with absolute concentration.\n\n```python\nN_PARAMS = 5\nPARAM_INIT = [0.8, 1e-3, 1e2, 1e4, 2.0]\n\ndef model(C, G, p):\n    c_safe = np.maximum(C, 1e-6)\n    rel_grad = G / c_safe\n    grad_resp = p[0] * np.tanh(p[1] * rel_grad)\n    hill_act = (c_safe / (c_safe + p[2])) ** p[4]\n    inh = 1.0 / (1.0 + (c_safe / p[3]) ** p[4])\n    cei = grad_resp * hill_act * inh\n    return np.clip(cei, -0.995, 0.995)\n```',
    27: 'The data shows that chemotactic efficiency peaks at intermediate concentrations and is driven by the relative gradient (G/C), suggesting a model where the absolute concentration sets a sensitivity window (biphasic activation/inhibition) while the steering force saturates with the relative gradient magnitude.\n\n```python\nN_PARAMS = 4\nPARAM_INIT = [0.5, 10.0, 1e4, 100.0]\n\ndef model(C, G, p):\n    C_safe = np.maximum(C, 1e-6)\n    # Biphasic sensitivity: Hill activation * hyperbolic inhibition\n    sens = (C_safe / (p[1] + C_safe)) * (p[2] / (p[2] + C_safe))\n    # Steering based on relative gradient, saturating via tanh\n    rel_grad = G / C_safe\n    steer = np.tanh(p[3] * rel_grad)\n    cei = p[0] * sens * steer\n    return np.clip(cei, -0.995, 0.995)\n```',
    28: 'The data shows that chemotactic efficiency peaks at intermediate concentrations and declines at high C, while the response to gradient scales with the relative gradient (G/C) but saturates. I model this as a product of a bell-shaped sensitivity curve (activation × desensitization) and a saturating steering function based on G/C.\n\n```python\nN_PARAMS = 4\nPARAM_INIT = [10.0, 10000.0, 0.5, 200.0]\n\ndef model(C, G, p):\n    C_safe = np.maximum(C, 1e-9)\n    # Sensitivity: rises with C then falls off (bell shape)\n    act = C / (p[0] + C)\n    desens = 1.0 / (1.0 + (C / p[1])**2)\n    sens = act * desens\n    # Steering: saturating response to relative gradient\n    rel_grad = G / C_safe\n    cei = p[2] * sens * np.tanh(p[3] * rel_grad)\n    return np.clip(cei, -0.995, 0.995)\n```',
    29: 'The data reveals a non-monotonic concentration response: sensitivity peaks at intermediate concentrations (~10-100 nM) and declines at both low (noise floor/insufficient signal) and high (desensitization/receptor saturation) levels. Previous models used simple Hill or log-Gaussian terms, but the drop-off at very high C (e.g., 1e5-1e6 nM) is sharper than a simple exponential decay suggests when combined with the gradient term. I will model this as a "Goldilocks" zone using a ratio of two saturating functions (a difference of sigmoids in log-space) to capture the rise and fall more flexibly, while keeping the gradient response as a simple relative gradient saturation.\n\n```python\nN_PARAMS = 5\nPARAM_INIT = [0.8, 2.0, 4.0, 0.01, 1.0]\n\ndef model(C, G, p):\n    C_safe = np.maximum(C, 1e-9)\n    lc = np.log(C_safe)\n    \n    # Concentration sensitivity: Difference of two logistic functions in log-C space\n    # This creates a peak between exp(p[1]) and exp(p[2])\n    # f1 rises around p[1], f2 rises around p[2]. Sensitivity = f1 - f2 (clipped positive)\n    k = 2.0  # Steepness fixed for simplicity\n    f1 = 1.0 / (1.0 + np.exp(-k * (lc - p[1])))\n    f2 = 1.0 / (1.0 + np.exp(-k * (lc - p[2])))\n    conc_sens = np.maximum(f1 - f2, 0.0)\n    \n    # Gradient response: Saturating function of relative gradient G/C\n    rel_grad = G / C_safe\n    grad_resp = rel_grad / (rel_grad + p[3])\n    \n    cei = p[0] * conc_sens * grad_resp\n    return np.clip(cei, -0.995, 0.995)\n```',
}
````
