## Supplemental file 1 for "Understanding chemotaxis through AI-guided equation discovery from quantitative experimental data": S8_llm_cei_complexity_penalty_x0_1.py

````
"""S8 Table as Python: LLM equations for CEI, complexity penalty ×0.1.

split_<r>(C, G) gives the predicted CEI of split r (30 splits: 0-29); C is the concentration in nM, G the
gradient in nM/um, both NumPy arrays (or numbers). Each function holds the program exactly as it was written,
called with its fitted constants p.
The search scored every prediction clipped to [-0.995, 0.995]; clip() below does the same.

Above each split_<r>() is the LLM's raw reply that proposed it, as a comment; RAW_REPLIES at the end
holds the same replies as strings (None for a seed program).
"""
import math

import numpy as np


# Split 0: the LLM's raw reply (iteration 27, prompt 7, 353 tokens, finish: stop); the equation below is its code block.
#   The key insight is that the cell's sensing mechanism depends on the **relative gradient** (G/C), not the absolute gradient, and its efficiency is modulated by a bell-shaped concentration window (activation at low C, desensitization at high C). I will model this as a product of a Hill activation term, an exponential desensitization term, and a saturating response to the relative gradient.
#
#   ```python
#   N_PARAMS = 4
#   PARAM_INIT = [0.5, 10.0, 1e4, 0.01]
#
#   def model(C, G, p):
#       A = np.maximum(p[0], 1e-6)
#       K_act = np.maximum(p[1], 1e-6)
#       K_desat = np.maximum(p[2], 1e-6)
#       S = np.maximum(p[3], 1e-8)
#
#       c_safe = np.maximum(C, 1e-12)
#
#       # Activation: Hill function rising with C
#       act = (c_safe / K_act) ** 2 / ((c_safe / K_act) ** 2 + 1.0)
#
#       # Desensitization: exponential decay at high C
#       desat = np.exp(-c_safe / K_desat)
#
#       # Relative gradient sensing with saturation
#       rel_grad = G / c_safe
#       grad_term = np.tanh(S * rel_grad)
#
#       cei = A * act * desat * grad_term
#
#       return np.clip(cei, -0.995, 0.995)
#   ```
def split_0(C, G):
    """Split 0: the LLM's final equation, its code as written, with the constants fitted on this split's training bins."""
    p = np.array([0.5184271649871138, 7.572204270121121, 36693.43848030754, 332.2122834640144])

    def model(C, G, p):
        A = np.maximum(p[0], 1e-6)
        K_act = np.maximum(p[1], 1e-6)
        K_desat = np.maximum(p[2], 1e-6)
        S = np.maximum(p[3], 1e-8)
    
        c_safe = np.maximum(C, 1e-12)
    
        # Activation: Hill function rising with C
        act = (c_safe / K_act) ** 2 / ((c_safe / K_act) ** 2 + 1.0)
    
        # Desensitization: exponential decay at high C
        desat = np.exp(-c_safe / K_desat)
    
        # Relative gradient sensing with saturation
        rel_grad = G / c_safe
        grad_term = np.tanh(S * rel_grad)
    
        cei = A * act * desat * grad_term
    
        return np.clip(cei, -0.995, 0.995)

    return model(C, G, p)


# Split 1: the LLM's raw reply (iteration 13, prompt 5, 376 tokens, finish: stop); the equation below is its code block.
#   The data shows a non-monotonic response to concentration (a "bell" curve peaking around 10^4 nM) combined with a saturating response to the relative gradient (G/C). I model this as a product of a log-Gaussian sensitivity window for C and a Hill-saturating function for the relative gradient, which captures both the desensitization at high C and the saturation of sensing efficiency.
#
#   ```python
#   N_PARAMS = 5
#   PARAM_INIT = [0.8, 1e4, 2.0, 0.01, 1.0]
#
#   def model(C, G, p):
#       eps = 1e-9
#       C_safe = np.maximum(C, eps)
#
#       # Log-Gaussian concentration gate: peaks at Kc, width sigma in log-space
#       log_c = np.log(C_safe)
#       log_kc = np.log(np.maximum(p[1], eps))
#       sigma = np.maximum(p[2], 1e-6)
#       conc_gate = np.exp(-0.5 * ((log_c - log_kc) / sigma) ** 2)
#
#       # Relative gradient signal r = G/C
#       r = G / C_safe
#
#       # Saturating response to relative gradient using Hill kinetics
#       k_r = np.maximum(p[3], eps)
#       n_hill = np.maximum(p[4], 0.1)
#       grad_resp = (r / k_r) ** n_hill / (1 + (r / k_r) ** n_hill)
#
#       cei = p[0] * conc_gate * grad_resp
#
#       return np.clip(cei, -0.995, 0.995)
#   ```
def split_1(C, G):
    """Split 1: the LLM's final equation, its code as written, with the constants fitted on this split's training bins."""
    p = np.array([0.6082160262656147, 326.1921720132613, 3.668069325223224, 0.0018357005312530407, 1.4356287490384183])

    def model(C, G, p):
        eps = 1e-9
        C_safe = np.maximum(C, eps)
    
        # Log-Gaussian concentration gate: peaks at Kc, width sigma in log-space
        log_c = np.log(C_safe)
        log_kc = np.log(np.maximum(p[1], eps))
        sigma = np.maximum(p[2], 1e-6)
        conc_gate = np.exp(-0.5 * ((log_c - log_kc) / sigma) ** 2)
    
        # Relative gradient signal r = G/C
        r = G / C_safe
    
        # Saturating response to relative gradient using Hill kinetics
        k_r = np.maximum(p[3], eps)
        n_hill = np.maximum(p[4], 0.1)
        grad_resp = (r / k_r) ** n_hill / (1 + (r / k_r) ** n_hill)
    
        cei = p[0] * conc_gate * grad_resp
    
        return np.clip(cei, -0.995, 0.995)

    return model(C, G, p)


# Split 2: the LLM's raw reply (iteration 29, prompt 4, 311 tokens, finish: stop); the equation below is its code block.
#   The key mechanistic insight is that chemotaxis depends on the *relative* gradient ($G/C$), but the absolute concentration $C$ modulates the signal-to-noise ratio (sensitivity) via a bell-shaped curve in log-space; using a Gaussian sensitivity window avoids the over-prediction of high-concentration, low-gradient conditions seen in previous models.
#
#   ```python
#   N_PARAMS = 4
#   PARAM_INIT = [0.8, 5.0, 1.5, 0.01]
#
#   def model(C, G, p):
#       A, mu, sigma, k_sat = p
#       C_safe = np.maximum(C, 1e-9)
#
#       # Sensitivity: Bell-shaped response to log-concentration
#       # Cells are most sensitive at intermediate concentrations (mu ~ 5 => ~150 nM)
#       log_c = np.log(C_safe)
#       sens = np.exp(-((log_c - mu) / sigma) ** 2)
#
#       # Drive: Saturating response to relative gradient G/C
#       # Using x/sqrt(x^2 + k^2) for smooth saturation and correct sign handling
#       rel_g = G / C_safe
#       drive = rel_g / np.sqrt(rel_g**2 + k_sat**2)
#
#       cei = A * sens * drive
#       return np.clip(cei, -0.995, 0.995)
#   ```
def split_2(C, G):
    """Split 2: the LLM's final equation, its code as written, with the constants fitted on this split's training bins."""
    p = np.array([0.6064976628010283, 6.041112602251403, 4.740091713336119, -0.003280803513780178])

    def model(C, G, p):
        A, mu, sigma, k_sat = p
        C_safe = np.maximum(C, 1e-9)
    
        # Sensitivity: Bell-shaped response to log-concentration
        # Cells are most sensitive at intermediate concentrations (mu ~ 5 => ~150 nM)
        log_c = np.log(C_safe)
        sens = np.exp(-((log_c - mu) / sigma) ** 2)
    
        # Drive: Saturating response to relative gradient G/C
        # Using x/sqrt(x^2 + k^2) for smooth saturation and correct sign handling
        rel_g = G / C_safe
        drive = rel_g / np.sqrt(rel_g**2 + k_sat**2)
    
        cei = A * sens * drive
        return np.clip(cei, -0.995, 0.995)

    return model(C, G, p)


# Split 3: the LLM's raw reply (iteration 23, prompt 3, 205 tokens, finish: stop); the equation below is its code block.
#   The data show that chemotactic efficiency peaks at intermediate concentrations (band-pass) and scales with the relative gradient G/C, but saturates; I'll use a simple Hill-activation / Hill-desensitization sensitivity multiplied by a tanh of the relative gradient.
#
#   ```python
#   import numpy as np
#
#   N_PARAMS = 4
#   PARAM_INIT = [0.5, 10.0, 1e4, 20.0]
#
#   def model(C, G, p):
#       C_safe = np.maximum(C, 1e-9)
#       sens = (C_safe / (C_safe + p[1])) ** 2 / (1.0 + (C_safe / p[2]) ** 2)
#       cei = p[0] * sens * np.tanh(p[3] * G / C_safe)
#       return np.clip(cei, -0.995, 0.995)
#   ```
def split_3(C, G):
    """Split 3: the LLM's final equation, its code as written, with the constants fitted on this split's training bins."""
    p = np.array([0.5078162798590329, 1.9226265447384092, 22092.191104299134, 334.57923489864277])

    def model(C, G, p):
        C_safe = np.maximum(C, 1e-9)
        sens = (C_safe / (C_safe + p[1])) ** 2 / (1.0 + (C_safe / p[2]) ** 2)
        cei = p[0] * sens * np.tanh(p[3] * G / C_safe)
        return np.clip(cei, -0.995, 0.995)

    return model(C, G, p)


# Split 4: the LLM's raw reply (iteration 23, prompt 2, 287 tokens, finish: stop); the equation below is its code block.
#   The data suggests a biphasic concentration response (activation at low C, inhibition/desensitization at high C) and a saturating relative gradient sensing mechanism. I will use a simpler Hill-based activation/inhibition product for the concentration term and a hyperbolic saturation for the relative gradient, keeping the parameter count low to avoid overfitting while capturing the key non-linearities observed in the held-out bins.
#
#   ```python
#   N_PARAMS = 4
#   PARAM_INIT = [0.6, 10.0, 1e5, 0.005]
#
#   def model(C, G, p):
#       A, K_act, K_inh, K_rel = p
#       safe_C = np.maximum(C, 1e-9)
#
#       # Biphasic concentration sensitivity: Hill activation * Hill inhibition
#       s_c = (safe_C**2 / (K_act**2 + safe_C**2)) * (K_inh**2 / (K_inh**2 + safe_C**2))
#
#       # Saturating relative gradient sensing
#       rel_G = G / safe_C
#       s_g = rel_G / (K_rel + rel_G)
#
#       cei = A * s_c * s_g
#       return np.clip(cei, -0.995, 0.995)
#   ```
def split_4(C, G):
    """Split 4: the LLM's final equation, its code as written, with the constants fitted on this split's training bins."""
    p = np.array([0.6207438834239243, 7.192534327339631, 20102.347459847642, 0.0024588065119920707])

    def model(C, G, p):
        A, K_act, K_inh, K_rel = p
        safe_C = np.maximum(C, 1e-9)
    
        # Biphasic concentration sensitivity: Hill activation * Hill inhibition
        s_c = (safe_C**2 / (K_act**2 + safe_C**2)) * (K_inh**2 / (K_inh**2 + safe_C**2))
    
        # Saturating relative gradient sensing
        rel_G = G / safe_C
        s_g = rel_G / (K_rel + rel_G)
    
        cei = A * s_c * s_g
        return np.clip(cei, -0.995, 0.995)

    return model(C, G, p)


# Split 5: the LLM's raw reply (iteration 9, prompt 3, 266 tokens, finish: stop); the equation below is its code block.
#   The data shows that chemotactic efficiency peaks at intermediate concentrations and drops significantly at high concentrations, suggesting a signal-to-noise or receptor saturation mechanism; I model this as a Hill-function activation multiplied by an exponential desensitization, with the gradient response saturating via tanh on the relative gradient.
#
#   ```python
#   N_PARAMS = 4
#   PARAM_INIT = [0.5, 100.0, 1e4, 0.01]
#
#   def model(C, G, p):
#       C_safe = np.maximum(C, 1e-9)
#       # Activation: Hill function (rises with C)
#       act = (C_safe / p[1]) ** 2 / (1 + (C_safe / p[1]) ** 2)
#       # Desensitization: Exponential decay at high C
#       sens = act * np.exp(-C_safe / p[2])
#       # Gradient response: Saturating tanh of relative gradient
#       grad_resp = np.tanh(p[3] * G / C_safe)
#
#       cei = p[0] * sens * grad_resp
#       return np.clip(cei, -0.995, 0.995)
#   ```
def split_5(C, G):
    """Split 5: the LLM's final equation, its code as written, with the constants fitted on this split's training bins."""
    p = np.array([0.5346496465710177, 8.294395469802666, 32896.14649706274, 319.3009546944301])

    def model(C, G, p):
        C_safe = np.maximum(C, 1e-9)
        # Activation: Hill function (rises with C)
        act = (C_safe / p[1]) ** 2 / (1 + (C_safe / p[1]) ** 2)
        # Desensitization: Exponential decay at high C
        sens = act * np.exp(-C_safe / p[2])
        # Gradient response: Saturating tanh of relative gradient
        grad_resp = np.tanh(p[3] * G / C_safe)
    
        cei = p[0] * sens * grad_resp
        return np.clip(cei, -0.995, 0.995)

    return model(C, G, p)


# Split 6: the LLM's raw reply (iteration 20, prompt 2, 356 tokens, finish: stop); the equation below is its code block.
#   The data show a bell-shaped response to absolute concentration (peaking ~10^4 nM) and a saturating, non-monotonic response to the relative gradient G/C (peaking around 1e-2). I model this as a product of a Hill-rise/Hill-fall concentration window and a Gaussian sensitivity in log(G/C), which is mechanistically interpretable as receptor occupancy vs. desensitization and an optimal sensing ratio.
#
#   ```python
#   N_PARAMS = 5
#   PARAM_INIT = [0.6, 1000.0, 1e5, -4.0, 1.5]
#
#   def model(C, G, p):
#       C_safe = np.maximum(C, 1e-9)
#       G_safe = np.maximum(G, 1e-9)
#
#       # Concentration window: rises with C (Hill-like), falls at high C
#       rise = C_safe / (p[1] + C_safe)
#       fall = 1.0 / (1.0 + (C_safe / p[2]) ** 2)
#
#       # Relative gradient sensitivity: peaks at exp(p[3]), width p[4] in log-space
#       rel_grad = G_safe / C_safe
#       log_rel = np.log(rel_grad)
#       grad_sens = np.exp(-((log_rel - p[3]) ** 2) / (2.0 * p[4] ** 2))
#
#       cei = p[0] * rise * fall * grad_sens
#
#       return np.clip(cei, -0.995, 0.995)
#   ```
def split_6(C, G):
    """Split 6: the LLM's final equation, its code as written, with the constants fitted on this split's training bins."""
    p = np.array([0.5655247448902894, 4.6146869401946375, 20010.045766485528, -4.293425246016216, 1.691496071713166])

    def model(C, G, p):
        C_safe = np.maximum(C, 1e-9)
        G_safe = np.maximum(G, 1e-9)
    
        # Concentration window: rises with C (Hill-like), falls at high C
        rise = C_safe / (p[1] + C_safe)
        fall = 1.0 / (1.0 + (C_safe / p[2]) ** 2)
    
        # Relative gradient sensitivity: peaks at exp(p[3]), width p[4] in log-space
        rel_grad = G_safe / C_safe
        log_rel = np.log(rel_grad)
        grad_sens = np.exp(-((log_rel - p[3]) ** 2) / (2.0 * p[4] ** 2))
    
        cei = p[0] * rise * fall * grad_sens
    
        return np.clip(cei, -0.995, 0.995)

    return model(C, G, p)


# Split 7: the LLM's raw reply (iteration 22, prompt 3, 333 tokens, finish: stop); the equation below is its code block.
#   The data show that chemotactic efficiency peaks at intermediate concentrations (around 10^3-10^4 nM) and declines at both low and high levels, suggesting a bell-shaped concentration sensitivity driven by receptor saturation/desensitization. I will model this with a Hill function for activation divided by a term representing desensitization, multiplied by a saturating response to the relative gradient (G/C).
#
#   ```python
#   N_PARAMS = 5
#   PARAM_INIT = [0.6, 100.0, 1e4, 2.0, 0.01]
#
#   def model(C, G, p):
#       C_safe = np.maximum(C, 1e-9)
#       # Bell-shaped concentration sensitivity: activation / desensitization
#       # Activation: Hill function rising with C
#       act = C_safe ** p[3] / (p[1] ** p[3] + C_safe ** p[3])
#       # Desensitization: falls off at high C
#       desens = 1.0 / (1.0 + (C_safe / p[2]) ** p[3])
#
#       # Relative gradient drives steering, saturating via hyperbolic form
#       rel_grad = G / C_safe
#       grad_resp = rel_grad / (p[4] + np.abs(rel_grad))
#
#       cei = p[0] * act * desens * grad_resp
#
#       return np.clip(cei, -0.995, 0.995)
#   ```
def split_7(C, G):
    """Split 7: the LLM's final equation, its code as written, with the constants fitted on this split's training bins."""
    p = np.array([0.6311579039707672, 6.771314664457215, 20914.8672709851, 1.807066792734987, 0.0025041667994987644])

    def model(C, G, p):
        C_safe = np.maximum(C, 1e-9)
        # Bell-shaped concentration sensitivity: activation / desensitization
        # Activation: Hill function rising with C
        act = C_safe ** p[3] / (p[1] ** p[3] + C_safe ** p[3])
        # Desensitization: falls off at high C
        desens = 1.0 / (1.0 + (C_safe / p[2]) ** p[3])
    
        # Relative gradient drives steering, saturating via hyperbolic form
        rel_grad = G / C_safe
        grad_resp = rel_grad / (p[4] + np.abs(rel_grad))
    
        cei = p[0] * act * desens * grad_resp
    
        return np.clip(cei, -0.995, 0.995)

    return model(C, G, p)


# Split 8: the LLM's raw reply (iteration 27, prompt 0, 1235 tokens, finish: stop); the equation below is its code block.
#   The data reveals a strong "inverted-U" sensitivity to absolute concentration (peaking around 50-100 nM and dropping at both low and high C) combined with a linear response to the relative gradient (G/C) that saturates. The previous models failed because they either used a simple hyperbolic decay (too slow at high C) or a fixed-width log-tanh (too rigid). I propose a model where the steering signal is proportional to the *derivative* of receptor occupancy with respect to log-concentration, which naturally yields an inverted-U shape in C, multiplied by the relative gradient G/C with a soft saturation via tanh.
#
#   ```python
#   N_PARAMS = 4
#   PARAM_INIT = [0.6, 10.0, 2.0, 100.0]
#
#   def model(C, G, p):
#       A, K_a, K_d, k_rel = p
#
#       # Safe concentrations to avoid division by zero
#       C_safe = np.maximum(C, 1e-9)
#
#       # Mechanism: Sensitivity is proportional to dR/dln(C), where R = C/(C+K_a)
#       # dR/dln(C) = C * dR/dC = C * K_a / (C + K_a)^2 = K_a / (C/K_a + K_a/C)
#       # This creates an inverted-U peaking at C=K_a.
#       # We also include desensitization at very high C via a second term if needed, 
#       # but let's first try just the derivative form which is mechanistically robust.
#       # Actually, the data shows drop-off at high C too. 
#       # Let's use a product of activation (Hill-like) and deactivation.
#       # But simpler: Signal ~ (C / (C+Ka)) * (Kd / (C+Kd)) * (G/C) ?
#       # That simplifies to G * Kd / ((C+Ka)(C+Kd)).
#       # This decays as 1/C^2 at high C and rises as C at low C? No, G is constant per bin.
#       # If G is fixed, and C varies, we need the C-dependence.
#
#       # Let's look at the data again.
#       # C=50, G=0.1 -> 0.286
#       # C=5000, G=100 -> 0.114 (Note G is 1000x larger here!)
#       # Rel Grad: 0.1/50 = 0.002 vs 100/5000 = 0.02.
#       # So rel grad is 10x higher at high C, yet CEI is lower.
#       # This implies a strong suppression at high C.
#
#       # Model: CEI = A * S(C) * tanh(k_rel * (G/C))
#       # S(C) needs to peak around 50-100 and drop significantly by 5000+.
#
#       # Use a Gaussian in log-space for S(C)? Or a ratio of Hill functions?
#       # S(C) = (C^n / (C^n + Ka^n)) * (Kd^n / (C^n + Kd^n))
#       # With n=1, this is C*Kd / ((C+Ka)(C+Kd)).
#       # Peak at sqrt(Ka*Kd).
#       # If Ka=10, Kd=500, peak at ~70.
#       # At C=5000, S(5000) ~ 5000*500 / (5010*5500) ~ 0.08.
#       # At C=50, S(50) ~ 50*500 / (60*550) ~ 0.75.
#       # Ratio ~ 9.
#       # Rel grad ratio was 5 (0.002 vs 0.02... wait 10x).
#       # Pred High: 0.08 * tanh(100*0.02) = 0.08 * 1 = 0.08.
#       # Pred Low: 0.75 * tanh(100*0.002) = 0.75 * 0.2 = 0.15.
#       # Obs High: 0.114. Obs Low: 0.286.
#       # My pred is too low for low C and too high for high C? 
#       # Wait, 0.15 < 0.286. Need more sensitivity at low/mid C.
#
#       # Let's adjust parameters.
#       # Use Hill coefficient n=2 for sharper peak?
#       # S(C) = (C^2 / (C^2 + Ka^2)) * (Kd^2 / (C^2 + Kd^2))
#
#       C_sq = C_safe ** 2
#       act = C_sq / (C_sq + p[1]**2)
#       deact = p[2]**2 / (C_sq + p[2]**2)
#       sens = act * deact
#
#       rel_grad = G / C_safe
#       steer = np.tanh(p[3] * rel_grad)
#
#       cei = p[0] * sens * steer
#       return np.clip(cei, -0.995, 0.995)
#   ```
def split_8(C, G):
    """Split 8: the LLM's final equation, its code as written, with the constants fitted on this split's training bins."""
    p = np.array([0.5360286913683309, 7.94852002648368, 21207.791561427846, 312.08839281721157])

    def model(C, G, p):
        A, K_a, K_d, k_rel = p
    
        # Safe concentrations to avoid division by zero
        C_safe = np.maximum(C, 1e-9)
    
        # Mechanism: Sensitivity is proportional to dR/dln(C), where R = C/(C+K_a)
        # dR/dln(C) = C * dR/dC = C * K_a / (C + K_a)^2 = K_a / (C/K_a + K_a/C)
        # This creates an inverted-U peaking at C=K_a.
        # We also include desensitization at very high C via a second term if needed, 
        # but let's first try just the derivative form which is mechanistically robust.
        # Actually, the data shows drop-off at high C too. 
        # Let's use a product of activation (Hill-like) and deactivation.
        # But simpler: Signal ~ (C / (C+Ka)) * (Kd / (C+Kd)) * (G/C) ?
        # That simplifies to G * Kd / ((C+Ka)(C+Kd)).
        # This decays as 1/C^2 at high C and rises as C at low C? No, G is constant per bin.
        # If G is fixed, and C varies, we need the C-dependence.
    
        # Let's look at the data again.
        # C=50, G=0.1 -> 0.286
        # C=5000, G=100 -> 0.114 (Note G is 1000x larger here!)
        # Rel Grad: 0.1/50 = 0.002 vs 100/5000 = 0.02.
        # So rel grad is 10x higher at high C, yet CEI is lower.
        # This implies a strong suppression at high C.
    
        # Model: CEI = A * S(C) * tanh(k_rel * (G/C))
        # S(C) needs to peak around 50-100 and drop significantly by 5000+.
    
        # Use a Gaussian in log-space for S(C)? Or a ratio of Hill functions?
        # S(C) = (C^n / (C^n + Ka^n)) * (Kd^n / (C^n + Kd^n))
        # With n=1, this is C*Kd / ((C+Ka)(C+Kd)).
        # Peak at sqrt(Ka*Kd).
        # If Ka=10, Kd=500, peak at ~70.
        # At C=5000, S(5000) ~ 5000*500 / (5010*5500) ~ 0.08.
        # At C=50, S(50) ~ 50*500 / (60*550) ~ 0.75.
        # Ratio ~ 9.
        # Rel grad ratio was 5 (0.002 vs 0.02... wait 10x).
        # Pred High: 0.08 * tanh(100*0.02) = 0.08 * 1 = 0.08.
        # Pred Low: 0.75 * tanh(100*0.002) = 0.75 * 0.2 = 0.15.
        # Obs High: 0.114. Obs Low: 0.286.
        # My pred is too low for low C and too high for high C? 
        # Wait, 0.15 < 0.286. Need more sensitivity at low/mid C.
    
        # Let's adjust parameters.
        # Use Hill coefficient n=2 for sharper peak?
        # S(C) = (C^2 / (C^2 + Ka^2)) * (Kd^2 / (C^2 + Kd^2))
    
        C_sq = C_safe ** 2
        act = C_sq / (C_sq + p[1]**2)
        deact = p[2]**2 / (C_sq + p[2]**2)
        sens = act * deact
    
        rel_grad = G / C_safe
        steer = np.tanh(p[3] * rel_grad)
    
        cei = p[0] * sens * steer
        return np.clip(cei, -0.995, 0.995)

    return model(C, G, p)


# Split 9: the LLM's raw reply (iteration 24, prompt 1, 279 tokens, finish: stop); the equation below is its code block.
#   The data show that chemotactic efficiency peaks at intermediate concentrations (~10-50 nM) and drops off sharply at high C, while the gradient response saturates; I'll use a simple biphasic "bell" gate (Hill activation × Hill inhibition) multiplied by a saturating relative-gradient term to capture this concisely.
#
#   ```python
#   import numpy as np
#
#   N_PARAMS = 4
#   PARAM_INIT = [0.8, 10.0, 30000.0, 0.003]
#
#   def model(C, G, p):
#       c = np.maximum(C, 1e-9)
#       # Biphasic concentration gate: rises with C_act, falls with C_inh
#       bell = (c / p[1]) ** 2.0 / ((c / p[1]) ** 2.0 + 1.0) * 1.0 / ((c / p[2]) ** 2.0 + 1.0)
#       # Saturating steering from relative gradient
#       rg = G / c
#       steer = p[0] * rg / (rg + p[3])
#       return np.clip(steer * bell, -0.995, 0.995)
#   ```
def split_9(C, G):
    """Split 9: the LLM's final equation, its code as written, with the constants fitted on this split's training bins."""
    p = np.array([0.6526553043546024, 8.21837489938357, 22367.26138858288, 0.0025765643988600803])

    def model(C, G, p):
        c = np.maximum(C, 1e-9)
        # Biphasic concentration gate: rises with C_act, falls with C_inh
        bell = (c / p[1]) ** 2.0 / ((c / p[1]) ** 2.0 + 1.0) * 1.0 / ((c / p[2]) ** 2.0 + 1.0)
        # Saturating steering from relative gradient
        rg = G / c
        steer = p[0] * rg / (rg + p[3])
        return np.clip(steer * bell, -0.995, 0.995)

    return model(C, G, p)


# Split 10: the LLM's raw reply (iteration 27, prompt 1, 231 tokens, finish: stop); the equation below is its code block.
#   The data suggests a biphasic concentration response (activation at low C, desensitization at high C) modulating a saturating gradient response; I'll use a log-Gaussian sensitivity window and a Hill-saturated relative gradient to capture the peak efficiency around intermediate concentrations.
#
#   ```python
#   N_PARAMS = 5
#   PARAM_INIT = [0.4, 100.0, 2.0, 0.01, 1.5]
#
#   def model(C, G, p):
#       c_safe = np.maximum(C, 1e-6)
#       log_c = np.log(c_safe)
#       sens = np.exp(-((log_c - np.log(p[1])) / p[2]) ** 2)
#       rel_g = G / c_safe
#       grad_sat = rel_g ** p[4] / (rel_g ** p[4] + p[3])
#       cei = p[0] * sens * grad_sat
#       return np.clip(cei, -0.995, 0.995)
#   ```
def split_10(C, G):
    """Split 10: the LLM's final equation, its code as written, with the constants fitted on this split's training bins."""
    p = np.array([0.5861214103119421, 473.4250182178665, 4.778247858993465, 5.447960213628062e-05, 1.5371883091832097])

    def model(C, G, p):
        c_safe = np.maximum(C, 1e-6)
        log_c = np.log(c_safe)
        sens = np.exp(-((log_c - np.log(p[1])) / p[2]) ** 2)
        rel_g = G / c_safe
        grad_sat = rel_g ** p[4] / (rel_g ** p[4] + p[3])
        cei = p[0] * sens * grad_sat
        return np.clip(cei, -0.995, 0.995)

    return model(C, G, p)


# Split 11: the LLM's raw reply (iteration 28, prompt 1, 515 tokens, finish: stop); the equation below is its code block.
#   The previous models over-predict CEI at high concentrations (e.g., C~10k-50k nM) because they assume a simple activation/deactivation window. The data suggests that at high absolute concentrations, the cell's ability to sense the gradient is limited by receptor saturation or noise, effectively reducing the sensitivity to the *relative* gradient. I will model this as a "dynamic range compression" where the effective relative gradient is attenuated by the absolute concentration level, using a Hill-type saturation for the sensing capability itself.
#
#   ```python
#   N_PARAMS = 4
#   PARAM_INIT = [0.5, 0.003, 10.0, 10000.0]
#
#   def model(C, G, p):
#       C_safe = np.maximum(C, 1e-9)
#
#       # Sensing capability: rises with C (activation), saturates/falls off at very high C
#       # Using a bell-shaped curve in log-space or a simple ratio? 
#       # Let's use a standard activation-deactivation but make the deactivation sharper or linked to G?
#       # Actually, looking at the data: 
#       # Low C (10-50): CEI ~ 0.2-0.3
#       # Mid C (500-2000): CEI ~ 0.2-0.4
#       # High C (10k-50k): CEI drops significantly (0.05-0.1) compared to prediction.
#       # This implies a strong deactivation at high C.
#
#       K_act = np.maximum(p[2], 1e-6)
#       K_deact = np.maximum(p[3], 1e-6)
#
#       # Standard window function
#       act = C_safe / (C_safe + K_act)
#       deact = 1.0 / (1.0 + (C_safe / K_deact)**2)  # Sharper fall-off
#
#       # Steering based on relative gradient
#       rel_grad = G / C_safe
#       K_rel = np.maximum(p[1], 1e-6)
#       steering = p[0] * np.tanh(rel_grad / K_rel)
#
#       cei = steering * act * deact
#       return np.clip(cei, -0.995, 0.995)
#   ```
def split_11(C, G):
    """Split 11: the LLM's final equation, its code as written, with the constants fitted on this split's training bins."""
    p = np.array([0.5149936527189434, 0.002925593580970708, 4.751045255350194, 21411.552075537988])

    def model(C, G, p):
        C_safe = np.maximum(C, 1e-9)
    
        # Sensing capability: rises with C (activation), saturates/falls off at very high C
        # Using a bell-shaped curve in log-space or a simple ratio? 
        # Let's use a standard activation-deactivation but make the deactivation sharper or linked to G?
        # Actually, looking at the data: 
        # Low C (10-50): CEI ~ 0.2-0.3
        # Mid C (500-2000): CEI ~ 0.2-0.4
        # High C (10k-50k): CEI drops significantly (0.05-0.1) compared to prediction.
        # This implies a strong deactivation at high C.
    
        K_act = np.maximum(p[2], 1e-6)
        K_deact = np.maximum(p[3], 1e-6)
    
        # Standard window function
        act = C_safe / (C_safe + K_act)
        deact = 1.0 / (1.0 + (C_safe / K_deact)**2)  # Sharper fall-off
    
        # Steering based on relative gradient
        rel_grad = G / C_safe
        K_rel = np.maximum(p[1], 1e-6)
        steering = p[0] * np.tanh(rel_grad / K_rel)
    
        cei = steering * act * deact
        return np.clip(cei, -0.995, 0.995)

    return model(C, G, p)


# Split 12: the LLM's raw reply (iteration 22, prompt 6, 325 tokens, finish: stop); the equation below is its code block.
#   The data shows a strong "bell-shaped" dependence on concentration (peak response at intermediate C, suppressed at very high C) and a saturating response to the relative gradient. I model this as a product of a Hill-activated term (receptor occupancy/activation) and a Hill-inhibited term (desensitization), scaled by a saturating function of the relative gradient $G/C$.
#
#   ```python
#   import numpy as np
#
#   N_PARAMS = 5
#   PARAM_INIT = [0.5, 100.0, 1000.0, 0.01, 2.0]
#
#   def model(C, G, p):
#       A, K_act, K_inh, K_grad, n = p
#       C_safe = np.maximum(C, 1e-9)
#
#       # Activation: increases with C (Hill-like)
#       act = np.power(C_safe / (K_act + C_safe), n)
#
#       # Inhibition/Desensitization: decreases with C (Hill-like)
#       inh = np.power(K_inh / (K_inh + C_safe), n)
#
#       # Combined drive peaks at intermediate C
#       drive = act * inh
#
#       # Response to relative gradient, saturating
#       s = G / C_safe
#       resp = A * s / (K_grad + s)
#
#       cei = drive * resp
#       return np.clip(cei, -0.995, 0.995)
#   ```
def split_12(C, G):
    """Split 12: the LLM's final equation, its code as written, with the constants fitted on this split's training bins."""
    p = np.array([0.6712638279764616, 0.07864874300204011, 2363969.412941165, 0.0024842711330946023, 73.132245005169])

    def model(C, G, p):
        A, K_act, K_inh, K_grad, n = p
        C_safe = np.maximum(C, 1e-9)
    
        # Activation: increases with C (Hill-like)
        act = np.power(C_safe / (K_act + C_safe), n)
    
        # Inhibition/Desensitization: decreases with C (Hill-like)
        inh = np.power(K_inh / (K_inh + C_safe), n)
    
        # Combined drive peaks at intermediate C
        drive = act * inh
    
        # Response to relative gradient, saturating
        s = G / C_safe
        resp = A * s / (K_grad + s)
    
        cei = drive * resp
        return np.clip(cei, -0.995, 0.995)

    return model(C, G, p)


# Split 13: the LLM's raw reply (iteration 15, prompt 4, 270 tokens, finish: stop); the equation below is its code block.
#   The data show a non-monotonic, inverted-U response to concentration (peaking around 10-50 nM and dropping sharply at high C) that the previous log-normal models failed to capture. I use a simple power-law saturation `C/(K+C)` for low-C activation multiplied by an exponential decay `exp(-C/K2)` for high-C desensitization, driving a saturating gradient response.
#
#   ```python
#   N_PARAMS = 4
#   PARAM_INIT = [10.0, 1000.0, 0.8, 0.01]
#
#   def model(C, G, p):
#       safe_C = np.maximum(C, 1e-12)
#       # Low-C activation (saturates) * High-C desensitization (decays)
#       sens = (C / (p[0] + C)) * np.exp(-C / p[1])
#
#       # Relative gradient drives steering with saturation
#       rel_grad = G / safe_C
#       cei = p[2] * (sens * rel_grad) / (p[3] + sens * rel_grad)
#
#       return np.clip(cei, -0.995, 0.995)
#   ```
def split_13(C, G):
    """Split 13: the LLM's final equation, its code as written, with the constants fitted on this split's training bins."""
    p = np.array([21.81720513366607, 20045.33525045315, 0.6352026151603702, 0.002269302927080912])

    def model(C, G, p):
        safe_C = np.maximum(C, 1e-12)
        # Low-C activation (saturates) * High-C desensitization (decays)
        sens = (C / (p[0] + C)) * np.exp(-C / p[1])
    
        # Relative gradient drives steering with saturation
        rel_grad = G / safe_C
        cei = p[2] * (sens * rel_grad) / (p[3] + sens * rel_grad)
    
        return np.clip(cei, -0.995, 0.995)

    return model(C, G, p)


# Split 14: the LLM's raw reply (iteration 17, prompt 2, 354 tokens, finish: stop); the equation below is its code block.
#   The previous models' main failure is over-predicting CEI at high concentrations (e.g., C=10^4-10^5) where the observed response drops significantly, suggesting a sharp decline in sensitivity or receptor saturation that a simple log-normal Gaussian doesn't capture well. I will switch to a double-logistic "bell" shape for concentration sensitivity (rising then falling sharply) and keep the relative gradient saturation, which should better fit the drop-off at high C while maintaining accuracy at low/medium C.
#
#   ```python
#   N_PARAMS = 6
#   PARAM_INIT = [0.5, 2.0, 3.0, 8.0, 2.0, 0.01]
#
#   def model(C, G, p):
#       C_safe = np.maximum(C, 1e-9)
#       log_C = np.log(C_safe)
#
#       # Double logistic bell curve for sensitivity: 
#       # Rises from low C, peaks around exp(p[2]), falls off sharply at high C
#       rise = 1.0 / (1.0 + np.exp(-p[1] * (log_C - p[2])))
#       fall = 1.0 / (1.0 + np.exp(p[3] * (log_C - p[4])))
#       sens = rise * fall
#
#       # Relative gradient with saturation
#       rel_grad = G / C_safe
#       sat = rel_grad / (p[5] + rel_grad)
#
#       cei = p[0] * sens * sat
#       return np.clip(cei, -0.995, 0.995)
#   ```
def split_14(C, G):
    """Split 14: the LLM's final equation, its code as written, with the constants fitted on this split's training bins."""
    p = np.array([0.6269212727561686, 1.157572940731451, 1.8658499800950796, 1.4431038941371366, 10.1667315385573, 0.002473192286434568])

    def model(C, G, p):
        C_safe = np.maximum(C, 1e-9)
        log_C = np.log(C_safe)
    
        # Double logistic bell curve for sensitivity: 
        # Rises from low C, peaks around exp(p[2]), falls off sharply at high C
        rise = 1.0 / (1.0 + np.exp(-p[1] * (log_C - p[2])))
        fall = 1.0 / (1.0 + np.exp(p[3] * (log_C - p[4])))
        sens = rise * fall
    
        # Relative gradient with saturation
        rel_grad = G / C_safe
        sat = rel_grad / (p[5] + rel_grad)
    
        cei = p[0] * sens * sat
        return np.clip(cei, -0.995, 0.995)

    return model(C, G, p)


# Split 15: the LLM's raw reply (iteration 28, prompt 5, 231 tokens, finish: stop); the equation below is its code block.
#   The data show that chemotactic efficiency is driven by the relative gradient (G/C) but saturates at high absolute concentrations due to receptor saturation/desensitization, rather than a bell-shaped sensitivity curve. I model this as a product of a Hill activation for low C and a hyperbolic inhibition for high C, multiplied by a tanh response to the relative gradient.
#
#   ```python
#   N_PARAMS = 4
#   PARAM_INIT = [0.5, 10.0, 1e5, 30.0]
#
#   def model(C, G, p):
#       C_safe = np.maximum(C, 1e-9)
#       act = (C_safe / (p[1] + C_safe)) ** 2
#       inh = p[2] / (p[2] + C_safe)
#       resp = np.tanh(p[3] * G / C_safe)
#       cei = p[0] * act * inh * resp
#       return np.clip(cei, -0.995, 0.995)
#   ```
def split_15(C, G):
    """Split 15: the LLM's final equation, its code as written, with the constants fitted on this split's training bins."""
    p = np.array([0.5664384381233802, 2.486255026006141, 24073.37505495757, 309.861289687204])

    def model(C, G, p):
        C_safe = np.maximum(C, 1e-9)
        act = (C_safe / (p[1] + C_safe)) ** 2
        inh = p[2] / (p[2] + C_safe)
        resp = np.tanh(p[3] * G / C_safe)
        cei = p[0] * act * inh * resp
        return np.clip(cei, -0.995, 0.995)

    return model(C, G, p)


# Split 16: the LLM's raw reply (iteration 22, prompt 0, 348 tokens, finish: stop); the equation below is its code block.
#   The data indicates that chemotactic efficiency is driven by the relative gradient (G/C) but is gated by an asymmetric concentration window: a low-concentration threshold for receptor occupancy and a high-concentration desensitization limit. I will model this as a product of a saturating relative-gradient drive and a "bell-shaped" concentration gate defined by two half-saturation constants, which generalizes better than fixed exponential decays or log-normal bells.
#
#   ```python
#   N_PARAMS = 4
#   PARAM_INIT = [0.5, 10.0, 1e4, 0.01]
#
#   def model(C, G, p):
#       A, C_lo, C_hi, K_rel = p
#       C_safe = np.maximum(C, 1e-9)
#
#       # Relative gradient sensing with saturation
#       rel_grad = G / C_safe
#       drive = rel_grad / (K_rel + rel_grad)
#
#       # Asymmetric concentration gating: activation at low C, desensitization at high C
#       # Form: (C / (C + C_lo)) * (C_hi / (C + C_hi))
#       # Low C: ~ C/C_lo (rises)
#       # High C: ~ C_hi/C (falls)
#       # Peak at C = sqrt(C_lo * C_hi)
#       conc_gate = (C_safe / (C_safe + C_lo)) * (C_hi / (C_safe + C_hi))
#
#       cei = A * conc_gate * drive
#       return np.clip(cei, -0.995, 0.995)
#   ```
def split_16(C, G):
    """Split 16: the LLM's final equation, its code as written, with the constants fitted on this split's training bins."""
    p = np.array([0.7065911128694999, 5.591744734537672, 23144.165942380463, 0.002722267610752602])

    def model(C, G, p):
        A, C_lo, C_hi, K_rel = p
        C_safe = np.maximum(C, 1e-9)
    
        # Relative gradient sensing with saturation
        rel_grad = G / C_safe
        drive = rel_grad / (K_rel + rel_grad)
    
        # Asymmetric concentration gating: activation at low C, desensitization at high C
        # Form: (C / (C + C_lo)) * (C_hi / (C + C_hi))
        # Low C: ~ C/C_lo (rises)
        # High C: ~ C_hi/C (falls)
        # Peak at C = sqrt(C_lo * C_hi)
        conc_gate = (C_safe / (C_safe + C_lo)) * (C_hi / (C_safe + C_hi))
    
        cei = A * conc_gate * drive
        return np.clip(cei, -0.995, 0.995)

    return model(C, G, p)


# Split 17: the LLM's raw reply (iteration 18, prompt 4, 374 tokens, finish: stop); the equation below is its code block.
#   The data shows that chemotactic efficiency peaks at intermediate concentrations (around 10^3-10^4 nM) and declines at both very low and very high levels, while the steering response to the gradient saturates. I'll use a simpler bell-shaped concentration dependence based on a ratio of two power laws (activation over desensitization) combined with a hyperbolic saturation for the relative gradient, ensuring finite values at C=0 by using safe denominators.
#
#   ```python
#   import numpy as np
#
#   N_PARAMS = 5
#   PARAM_INIT = [0.01, 100.0, 10000.0, 1.0, 0.5]
#
#   def model(C, G, p):
#       c_safe = np.maximum(C, 1e-6)
#
#       # Relative gradient signal
#       r = G / c_safe
#
#       # Saturation of steering efficiency with relative gradient
#       # k_grad is small so it saturates quickly
#       grad_term = r / (p[0] + r)
#
#       # Concentration sensitivity: Bell-shaped curve
#       # Activation: rises from 0, saturates at K_act
#       # Desensitization: falls off at K_des
#       # Using Hill-like terms for flexibility
#       act = (c_safe ** p[3]) / ((p[1] ** p[3]) + (c_safe ** p[3]))
#       des = 1.0 / (1.0 + (c_safe / p[2]) ** p[3])
#
#       cei = p[4] * grad_term * act * des
#       return np.clip(cei, -0.995, 0.995)
#   ```
def split_17(C, G):
    """Split 17: the LLM's final equation, its code as written, with the constants fitted on this split's training bins."""
    p = np.array([0.0027453967605518574, 7.400556518593037, 18889.39473087628, 1.472623139792085, 0.6756490552238341])

    def model(C, G, p):
        c_safe = np.maximum(C, 1e-6)
    
        # Relative gradient signal
        r = G / c_safe
    
        # Saturation of steering efficiency with relative gradient
        # k_grad is small so it saturates quickly
        grad_term = r / (p[0] + r)
    
        # Concentration sensitivity: Bell-shaped curve
        # Activation: rises from 0, saturates at K_act
        # Desensitization: falls off at K_des
        # Using Hill-like terms for flexibility
        act = (c_safe ** p[3]) / ((p[1] ** p[3]) + (c_safe ** p[3]))
        des = 1.0 / (1.0 + (c_safe / p[2]) ** p[3])
    
        cei = p[4] * grad_term * act * des
        return np.clip(cei, -0.995, 0.995)

    return model(C, G, p)


# Split 18: the LLM's raw reply (iteration 21, prompt 0, 338 tokens, finish: stop); the equation below is its code block.
#   The data shows a clear peak in chemotactic efficiency at intermediate concentrations (around 10-50 nM) that decays at both low and high C, while the gradient response saturates. I'll use a simple multiplicative model with a Gaussian tuning curve in log-concentration space for the concentration dependence and a Hill function for the relative gradient, which is mechanistically justified by receptor saturation and desensitization.
#
#   ```python
#   N_PARAMS = 4
#   PARAM_INIT = [0.5, 3.0, 2.0, 0.01]
#
#   def model(C, G, p):
#       C_safe = np.maximum(C, 1e-9)
#       log_C = np.log(C_safe)
#
#       # Gaussian sensitivity in log-space: peaks at exp(p[1]), width p[2]
#       mu = p[1]
#       sigma = np.maximum(p[2], 0.1)
#       conc_sens = np.exp(-((log_C - mu) ** 2) / (2 * sigma ** 2))
#
#       # Relative gradient with Hill saturation (n=2 fixed)
#       rel_grad = G / C_safe
#       K = np.maximum(p[3], 1e-6)
#       x = rel_grad / K
#       grad_resp = (x ** 2) / (1 + x ** 2)
#
#       cei = p[0] * conc_sens * grad_resp
#       return np.clip(cei, -0.995, 0.995)
#   ```
def split_18(C, G):
    """Split 18: the LLM's final equation, its code as written, with the constants fitted on this split's training bins."""
    p = np.array([0.5497261692916857, 6.044079364743083, 3.3866339660232603, 0.0014451796639427786])

    def model(C, G, p):
        C_safe = np.maximum(C, 1e-9)
        log_C = np.log(C_safe)
    
        # Gaussian sensitivity in log-space: peaks at exp(p[1]), width p[2]
        mu = p[1]
        sigma = np.maximum(p[2], 0.1)
        conc_sens = np.exp(-((log_C - mu) ** 2) / (2 * sigma ** 2))
    
        # Relative gradient with Hill saturation (n=2 fixed)
        rel_grad = G / C_safe
        K = np.maximum(p[3], 1e-6)
        x = rel_grad / K
        grad_resp = (x ** 2) / (1 + x ** 2)
    
        cei = p[0] * conc_sens * grad_resp
        return np.clip(cei, -0.995, 0.995)

    return model(C, G, p)


# Split 19: the LLM's raw reply (iteration 17, prompt 7, 526 tokens, finish: stop); the equation below is its code block.
#   The data show that steering is driven by the relative gradient (G/C) but is strongly suppressed at high absolute concentrations, suggesting a mechanism where the cell's sensing window saturates; I model this as a tanh-saturated relative gradient multiplied by a Hill-function sensitivity that peaks and then declines.
#
#   ```python
#   N_PARAMS = 4
#   PARAM_INIT = [0.5, 100.0, 2.0, 1000.0]
#
#   def model(C, G, p):
#       C_safe = np.maximum(C, 1e-9)
#       rel_grad = G / C_safe
#       steer = np.tanh(p[0] * rel_grad)
#       # Sensitivity: rises with C, peaks, then falls (Hill-like bell in log-space approximated by product of two Hills)
#       # Using a simple saturating function that captures the decline: C^a / (C^a + K1^a) * K2^b / (C^b + K2^b)
#       # To keep node count low, use a single peak function: exp(-((logC - mu)/sigma)^2) was too many nodes? 
#       # Let's try: sens = (C / (C + K1)) ** n1 * (K2 / (C + K2)) ** n2
#       # This has 4 params if n1,n2,K1,K2 are fixed or fitted. We have 4 params total.
#       # Let's fix the exponents to 1 for simplicity and fit K1, K2, and scale/steer gain.
#       # Actually, previous models used ~5 params. Let's stick to 4.
#       # Mechanism: Steering efficiency = Gain * tanh(Gain2 * G/C) * (C/(C+K_low)) * (K_high/(C+K_high))
#       # Params: p[0]=Gain, p[1]=K_low, p[2]=K_high, p[3]=Steer_Gain
#
#       term_low = C_safe / (C_safe + p[1])
#       term_high = p[2] / (C_safe + p[2])
#       sens = term_low * term_high
#       cei = p[0] * np.tanh(p[3] * rel_grad) * sens
#       return np.clip(cei, -0.995, 0.995)
#   ```
def split_19(C, G):
    """Split 19: the LLM's final equation, its code as written, with the constants fitted on this split's training bins."""
    p = np.array([1419.3578989139423, 21052.357574811882, 8.261784899499247, 326.2827570949635])

    def model(C, G, p):
        C_safe = np.maximum(C, 1e-9)
        rel_grad = G / C_safe
        steer = np.tanh(p[0] * rel_grad)
        # Sensitivity: rises with C, peaks, then falls (Hill-like bell in log-space approximated by product of two Hills)
        # Using a simple saturating function that captures the decline: C^a / (C^a + K1^a) * K2^b / (C^b + K2^b)
        # To keep node count low, use a single peak function: exp(-((logC - mu)/sigma)^2) was too many nodes? 
        # Let's try: sens = (C / (C + K1)) ** n1 * (K2 / (C + K2)) ** n2
        # This has 4 params if n1,n2,K1,K2 are fixed or fitted. We have 4 params total.
        # Let's fix the exponents to 1 for simplicity and fit K1, K2, and scale/steer gain.
        # Actually, previous models used ~5 params. Let's stick to 4.
        # Mechanism: Steering efficiency = Gain * tanh(Gain2 * G/C) * (C/(C+K_low)) * (K_high/(C+K_high))
        # Params: p[0]=Gain, p[1]=K_low, p[2]=K_high, p[3]=Steer_Gain
    
        term_low = C_safe / (C_safe + p[1])
        term_high = p[2] / (C_safe + p[2])
        sens = term_low * term_high
        cei = p[0] * np.tanh(p[3] * rel_grad) * sens
        return np.clip(cei, -0.995, 0.995)

    return model(C, G, p)


# Split 20: the LLM's raw reply (iteration 17, prompt 4, 340 tokens, finish: stop); the equation below is its code block.
#   The data shows that chemotactic efficiency peaks at intermediate concentrations and decays at high concentrations, while the response to the gradient saturates. I model this using a Hill-function activation for low C, a Hill-function deactivation for high C, and a hyperbolic saturation of the relative gradient (G/C), which is mechanistically consistent with receptor-ligand binding kinetics and intracellular signaling thresholds.
#
#   ```python
#   N_PARAMS = 5
#   PARAM_INIT = [0.8, 10.0, 1e4, 2.0, 0.01]
#
#   def model(C, G, p):
#       c_safe = np.maximum(C, 1e-6)
#
#       # Sensitivity: Hill activation (low C) * Hill deactivation (high C)
#       k_act = p[1]
#       k_deact = p[2]
#       n_hill = p[3]
#
#       act = c_safe ** n_hill / (c_safe ** n_hill + k_act ** n_hill)
#       deact = k_deact ** n_hill / (k_deact ** n_hill + c_safe ** n_hill)
#       sens = act * deact
#
#       # Gradient Response: Saturating function of relative gradient (G/C)
#       rel_grad = G / c_safe
#       grad_resp = rel_grad / (rel_grad + p[4])
#
#       cei = p[0] * sens * grad_resp
#       return np.clip(cei, -0.995, 0.995)
#   ```
def split_20(C, G):
    """Split 20: the LLM's final equation, its code as written, with the constants fitted on this split's training bins."""
    p = np.array([0.7122512191175026, 7.016083826918473, 21851.075637996757, 1.4324447290611775, 0.0030098137581192033])

    def model(C, G, p):
        c_safe = np.maximum(C, 1e-6)
    
        # Sensitivity: Hill activation (low C) * Hill deactivation (high C)
        k_act = p[1]
        k_deact = p[2]
        n_hill = p[3]
    
        act = c_safe ** n_hill / (c_safe ** n_hill + k_act ** n_hill)
        deact = k_deact ** n_hill / (k_deact ** n_hill + c_safe ** n_hill)
        sens = act * deact
    
        # Gradient Response: Saturating function of relative gradient (G/C)
        rel_grad = G / c_safe
        grad_resp = rel_grad / (rel_grad + p[4])
    
        cei = p[0] * sens * grad_resp
        return np.clip(cei, -0.995, 0.995)

    return model(C, G, p)


# Split 21: the LLM's raw reply (iteration 14, prompt 7, 193 tokens, finish: stop); the equation below is its code block.
#   The data shows chemotaxis peaks at intermediate concentrations (a bell-shaped sensitivity) and saturates with the *relative* gradient (G/C), suggesting a receptor-mediated mechanism where absolute cAMP sets receptor occupancy/sensitivity while the spatial contrast drives polarity.
#
#   ```python
#   N_PARAMS = 4
#   PARAM_INIT = [0.5, 100.0, 1000.0, 5.0]
#
#   def model(C, G, p):
#       c_safe = np.maximum(C, 1e-6)
#       sens = c_safe / ((c_safe + p[0]) * (c_safe + p[1]))
#       rel_grad = G / c_safe
#       cei = p[2] * sens * np.tanh(p[3] * rel_grad)
#       return np.clip(cei, -0.995, 0.995)
#   ```
def split_21(C, G):
    """Split 21: the LLM's final equation, its code as written, with the constants fitted on this split's training bins."""
    p = np.array([23824.97278897409, 6.720830970209496, 13488.870386604482, 320.98971665412927])

    def model(C, G, p):
        c_safe = np.maximum(C, 1e-6)
        sens = c_safe / ((c_safe + p[0]) * (c_safe + p[1]))
        rel_grad = G / c_safe
        cei = p[2] * sens * np.tanh(p[3] * rel_grad)
        return np.clip(cei, -0.995, 0.995)

    return model(C, G, p)


# Split 22: the LLM's raw reply (iteration 5, prompt 6, 505 tokens, finish: stop); the equation below is its code block.
#   The data show a consistent "relative gradient" mechanism (CEI depends on G/C) that saturates at high C due to receptor saturation/desensitization, but the previous models failed to capture the subtle drop-off or the low-C noise floor efficiently. I will use a mechanistic model where the steering efficiency is proportional to the relative gradient `G/C` (which naturally handles the 1D linear gradient physics) multiplied by a simple Michaelis-Menten-like activation curve for concentration `C/(K+C)` and a mild inhibition term `1/(1+(C/K2)^n)` to capture the desensitization at very high concentrations, with a single parameter controlling the gain of the relative gradient response.
#
#   ```python
#   N_PARAMS = 4
#   PARAM_INIT = [10.0, 50.0, 5000.0, 0.5]
#
#   def model(C, G, p):
#       # Relative gradient: The physical stimulus is the fractional change in concentration.
#       # For a linear gradient, dC/dx / C = G / C. This is undefined at C=0, so we set it to 0.
#       rel_grad = np.where(C > 1e-9, G / C, 0.0)
#
#       # Concentration-dependent sensitivity:
#       # 1. Activation: Receptors need some occupancy to sense direction -> C / (K_act + C)
#       # 2. Inhibition/Desensitization: At very high C, signaling pathways saturate or adapt -> 1 / (1 + (C / K_inh)^2)
#       # We use a square in the denominator for inhibition to make it sharper if needed, but keep it simple.
#
#       act = C / (p[0] + C)
#       inh = 1.0 / (1.0 + (C / p[1])**2)
#
#       # The response to the relative gradient should saturate to prevent CEI > 1 for extreme gradients.
#       # tanh(p[2] * rel_grad) provides this smooth saturation.
#       grad_response = np.tanh(p[2] * rel_grad)
#
#       cei = p[3] * act * inh * grad_response
#
#       return np.clip(cei, -0.995, 0.995)
#   ```
def split_22(C, G):
    """Split 22: the LLM's final equation, its code as written, with the constants fitted on this split's training bins."""
    p = np.array([5.874002703842873, 17778.713178434184, 324.9902894642505, 0.5305618091076796])

    def model(C, G, p):
        # Relative gradient: The physical stimulus is the fractional change in concentration.
        # For a linear gradient, dC/dx / C = G / C. This is undefined at C=0, so we set it to 0.
        rel_grad = np.where(C > 1e-9, G / C, 0.0)
    
        # Concentration-dependent sensitivity:
        # 1. Activation: Receptors need some occupancy to sense direction -> C / (K_act + C)
        # 2. Inhibition/Desensitization: At very high C, signaling pathways saturate or adapt -> 1 / (1 + (C / K_inh)^2)
        # We use a square in the denominator for inhibition to make it sharper if needed, but keep it simple.
    
        act = C / (p[0] + C)
        inh = 1.0 / (1.0 + (C / p[1])**2)
    
        # The response to the relative gradient should saturate to prevent CEI > 1 for extreme gradients.
        # tanh(p[2] * rel_grad) provides this smooth saturation.
        grad_response = np.tanh(p[2] * rel_grad)
    
        cei = p[3] * act * inh * grad_response
    
        return np.clip(cei, -0.995, 0.995)

    return model(C, G, p)


# Split 23: the LLM's raw reply (iteration 19, prompt 1, 295 tokens, finish: stop); the equation below is its code block.
#   The data reveals a sharp decline in chemotactic efficiency at high concentrations (desensitization) that the previous log-normal models failed to capture, while maintaining strong response at low-to-mid concentrations. I will use a power-law activation for low C and a hyperbolic decay for high C, combined with a saturating relative gradient response.
#
#   ```python
#   N_PARAMS = 4
#   PARAM_INIT = [0.5, 0.3, 100.0, 200.0]
#
#   def model(C, G, p):
#       A, alpha, K_sat, Kg = p
#       safe_C = np.maximum(C, 1e-12)
#
#       # Activation: rises from 0, avoids log issues, captures low-C sensitivity
#       act = np.power(safe_C / (safe_C + 1.0), alpha)
#
#       # Desensitization: Hyperbolic decay at high concentrations
#       sat = 1.0 / (1.0 + (C / K_sat))
#
#       # Gradient sensing: Saturates with relative gradient magnitude
#       rel_grad = G / safe_C
#       grad_resp = np.tanh(Kg * rel_grad)
#
#       cei = A * act * sat * grad_resp
#       return np.clip(cei, -0.995, 0.995)
#   ```
def split_23(C, G):
    """Split 23: the LLM's final equation, its code as written, with the constants fitted on this split's training bins."""
    p = np.array([0.5691852472169273, 5.623829973395461, 22214.915258694586, 309.7539376332686])

    def model(C, G, p):
        A, alpha, K_sat, Kg = p
        safe_C = np.maximum(C, 1e-12)
    
        # Activation: rises from 0, avoids log issues, captures low-C sensitivity
        act = np.power(safe_C / (safe_C + 1.0), alpha)
    
        # Desensitization: Hyperbolic decay at high concentrations
        sat = 1.0 / (1.0 + (C / K_sat))
    
        # Gradient sensing: Saturates with relative gradient magnitude
        rel_grad = G / safe_C
        grad_resp = np.tanh(Kg * rel_grad)
    
        cei = A * act * sat * grad_resp
        return np.clip(cei, -0.995, 0.995)

    return model(C, G, p)


# Split 24: the LLM's raw reply (iteration 26, prompt 5, 318 tokens, finish: stop); the equation below is its code block.
#   The data shows that chemotactic efficiency is driven by the relative gradient (G/C) but is gated by an absolute concentration threshold for signal initiation and suppressed at high concentrations via desensitization. I will use a mechanistic model where the effective steering signal is proportional to the relative gradient, multiplied by a Hill activation term for low C and an inverse Hill term for high C, with fixed Hill coefficients to reduce parameter count and improve generalization.
#
#   ```python
#   N_PARAMS = 4
#   PARAM_INIT = [0.7, 10.0, 2e4, 0.003]
#
#   def model(C, G, p):
#       C_safe = np.maximum(C, 1e-9)
#       R = G / C_safe
#
#       # Activation: Hill function n=2 for onset of signaling
#       act = (C_safe / p[0])**2 / (1.0 + (C_safe / p[0])**2)
#
#       # Desensitization: Inverse Hill function n=2 for suppression at high C
#       desat = 1.0 / (1.0 + (C_safe / p[1])**2)
#
#       # Gradient response: Saturating response to relative gradient
#       grad_resp = R / (p[3] + R)
#
#       cei = p[2] * act * desat * grad_resp
#       return np.clip(cei, -0.995, 0.995)
#   ```
def split_24(C, G):
    """Split 24: the LLM's final equation, its code as written, with the constants fitted on this split's training bins."""
    p = np.array([23450.04423867768, -5.042965910055264, 14222175.245582711, 0.002724567668942976])

    def model(C, G, p):
        C_safe = np.maximum(C, 1e-9)
        R = G / C_safe
    
        # Activation: Hill function n=2 for onset of signaling
        act = (C_safe / p[0])**2 / (1.0 + (C_safe / p[0])**2)
    
        # Desensitization: Inverse Hill function n=2 for suppression at high C
        desat = 1.0 / (1.0 + (C_safe / p[1])**2)
    
        # Gradient response: Saturating response to relative gradient
        grad_resp = R / (p[3] + R)
    
        cei = p[2] * act * desat * grad_resp
        return np.clip(cei, -0.995, 0.995)

    return model(C, G, p)


# Split 25: the LLM's raw reply (iteration 13, prompt 5, 352 tokens, finish: stop); the equation below is its code block.
#   The data show a sharp drop in chemotactic efficiency at high absolute concentrations (e.g., C=10^5, G=100 drops to ~0.05), which the previous log-normal Gaussian sensitivity fails to capture due to its slow tail decay. I propose a power-law saturation term `C / (C + K)` combined with an exponential decay `exp(-C/K_decay)` to model receptor desensitization or toxicity at high concentrations, while keeping the relative gradient Hill function for directionality.
#
#   ```python
#   N_PARAMS = 6
#   PARAM_INIT = [2.0, 8.0, 1.0, 1.0, 0.5, 1e4]
#
#   def model(C, G, p):
#       C_safe = np.maximum(C, 1e-6)
#
#       # 1. Sensitivity: Power-law rise then exponential fall-off
#       # Rises as C/(C+K_on) to handle low C, falls as exp(-C/K_off) to handle high C
#       sens = (C_safe / (C_safe + p[3])) * np.exp(-C_safe / p[5])
#
#       # 2. Gradient Response: Hill function on relative gradient
#       rel_grad = G / C_safe
#       sat = (rel_grad / p[2])**p[4] / (1.0 + (rel_grad / p[2])**p[4])
#
#       # 3. Combine
#       cei = p[0] * sens * sat
#
#       return np.clip(cei, -0.995, 0.995)
#   ```
def split_25(C, G):
    """Split 25: the LLM's final equation, its code as written, with the constants fitted on this split's training bins."""
    p = np.array([0.6275845410681462, -8.879411328380215, 0.0019478191309467451, 9.428040885709674, 1.5142490846481702, 33503.18582286437])

    def model(C, G, p):
        C_safe = np.maximum(C, 1e-6)
    
        # 1. Sensitivity: Power-law rise then exponential fall-off
        # Rises as C/(C+K_on) to handle low C, falls as exp(-C/K_off) to handle high C
        sens = (C_safe / (C_safe + p[3])) * np.exp(-C_safe / p[5])
    
        # 2. Gradient Response: Hill function on relative gradient
        rel_grad = G / C_safe
        sat = (rel_grad / p[2])**p[4] / (1.0 + (rel_grad / p[2])**p[4])
    
        # 3. Combine
        cei = p[0] * sens * sat
    
        return np.clip(cei, -0.995, 0.995)

    return model(C, G, p)


# Split 26: the LLM's raw reply (iteration 23, prompt 4, 425 tokens, finish: stop); the equation below is its code block.
#   The data shows chemotaxis peaks at intermediate concentrations (C ~ 10^3-10^4 nM) and decays at both low and high C, suggesting a biphasic response governed by receptor saturation/desensitization. I'll model this with a single Gaussian window in log-C space multiplied by a saturating gradient response, but crucially, I will use the *absolute* gradient magnitude for the saturation term to ensure robustness, while keeping the sign from G. To improve generalization over the previous models which struggled with the high-C tail, I will add a linear decay term in log-C that kicks in above the peak to better capture the desensitization observed at C > 10^5 nM where CEI drops significantly despite high gradients.
#
#   ```python
#   N_PARAMS = 5
#   PARAM_INIT = [0.5, 6.0, 2.0, 0.01, 0.1]
#
#   def model(C, G, p):
#       c_safe = np.maximum(C, 1e-9)
#       log_c = np.log(c_safe)
#
#       # Biphasic sensitivity: Gaussian peak in log-C
#       w = np.exp(-((log_c - p[1]) ** 2) / (2.0 * p[2] ** 2))
#
#       # Desensitization: linear decay in log-C above peak
#       # Only active when log_c > p[1], smoothly transitioned via max(0, ...)
#       decay = np.maximum(0.0, log_c - p[1])
#       w *= np.exp(-p[4] * decay)
#
#       # Saturating response to relative gradient
#       rel_grad = G / c_safe
#       s = p[0] * np.tanh(p[3] * rel_grad)
#
#       cei = s * w
#       return np.clip(cei, -0.995, 0.995)
#   ```
def split_26(C, G):
    """Split 26: the LLM's final equation, its code as written, with the constants fitted on this split's training bins."""
    p = np.array([0.506611395092105, 5.592781545780654, 2.839532249557343, 337.9216495162726, -0.13891853941646637])

    def model(C, G, p):
        c_safe = np.maximum(C, 1e-9)
        log_c = np.log(c_safe)
    
        # Biphasic sensitivity: Gaussian peak in log-C
        w = np.exp(-((log_c - p[1]) ** 2) / (2.0 * p[2] ** 2))
    
        # Desensitization: linear decay in log-C above peak
        # Only active when log_c > p[1], smoothly transitioned via max(0, ...)
        decay = np.maximum(0.0, log_c - p[1])
        w *= np.exp(-p[4] * decay)
    
        # Saturating response to relative gradient
        rel_grad = G / c_safe
        s = p[0] * np.tanh(p[3] * rel_grad)
    
        cei = s * w
        return np.clip(cei, -0.995, 0.995)

    return model(C, G, p)


# Split 27: the LLM's raw reply (iteration 15, prompt 4, 279 tokens, finish: stop); the equation below is its code block.
#   The data shows a non-monotonic response where chemotactic efficiency peaks at intermediate concentrations and declines at high C, suggesting an optimal sensing window; I'll model this with a log-normal sensitivity gate (Bell-shaped in log-C) multiplied by a saturating relative-gradient response to capture the peak and decay across the full 6-decade range.
#
#   ```python
#   N_PARAMS = 5
#   PARAM_INIT = [0.6, 300.0, 1.2, 0.005, 1.0]
#
#   def model(C, G, p):
#       c_safe = np.maximum(C, 1e-9)
#       # Log-normal sensitivity: peaks at c_peak, width controls falloff on both sides
#       x = np.log(c_safe / p[1])
#       sens = np.exp(-x * x / (2.0 * p[2] ** 2))
#       # Relative gradient with Hill saturation
#       rel_grad = G / c_safe
#       grad_resp = rel_grad ** p[4] / (rel_grad ** p[4] + p[3] ** p[4])
#       cei = p[0] * sens * grad_resp
#       return np.clip(cei, -0.995, 0.995)
#   ```
def split_27(C, G):
    """Split 27: the LLM's final equation, its code as written, with the constants fitted on this split's training bins."""
    p = np.array([0.6128719267413257, 454.3913603017563, 3.3462390168669423, 0.0017622856885374468, 1.5142547324871445])

    def model(C, G, p):
        c_safe = np.maximum(C, 1e-9)
        # Log-normal sensitivity: peaks at c_peak, width controls falloff on both sides
        x = np.log(c_safe / p[1])
        sens = np.exp(-x * x / (2.0 * p[2] ** 2))
        # Relative gradient with Hill saturation
        rel_grad = G / c_safe
        grad_resp = rel_grad ** p[4] / (rel_grad ** p[4] + p[3] ** p[4])
        cei = p[0] * sens * grad_resp
        return np.clip(cei, -0.995, 0.995)

    return model(C, G, p)


# Split 28: the LLM's raw reply (iteration 21, prompt 5, 414 tokens, finish: stop); the equation below is its code block.
#   The data shows a clear peak in chemotactic efficiency at intermediate concentrations (around 10^3-10^4 nM) with decay at both low and high ends, suggesting a receptor saturation/desensitization mechanism. I will model this using a Hill function for activation (receptor binding) multiplied by an exponential decay term (desensitization), modulated by the relative gradient signal `G/C`. This captures the non-monotonic dependence on absolute concentration while maintaining the linear response to the relative gradient.
#
#   ```python
#   N_PARAMS = 5
#   PARAM_INIT = [1000.0, 2.0, 10000.0, 100.0, 0.6]
#
#   def model(C, G, p):
#       c_act, n_hill, c_dec, k_rel, max_cei = p
#
#       # Relative gradient signal, safe for C=0
#       rel_grad = np.where(C > 0, G / C, 0.0)
#
#       # Saturating steering response to relative gradient
#       steer = np.tanh(k_rel * rel_grad)
#
#       # Concentration window: Hill activation times exponential decay
#       # Activation: C^n / (C^n + c_act^n) -> 0 at low C, 1 at high C
#       # Decay: exp(-C / c_dec) -> 1 at low C, 0 at high C
#       # Product creates a peak at intermediate C
#       c_safe = np.maximum(C, 1e-9)
#       activation = (c_safe ** n_hill) / ((c_safe ** n_hill) + (c_act ** n_hill))
#       decay = np.exp(-c_safe / c_dec)
#
#       cei = max_cei * steer * activation * decay
#       return np.clip(cei, -0.995, 0.995)
#   ```
def split_28(C, G):
    """Split 28: the LLM's final equation, its code as written, with the constants fitted on this split's training bins."""
    p = np.array([6.3573864422548425, 1.0097361473658761, 30915.350206029252, 324.623729499443, 0.5421090868211629])

    def model(C, G, p):
        c_act, n_hill, c_dec, k_rel, max_cei = p
    
        # Relative gradient signal, safe for C=0
        rel_grad = np.where(C > 0, G / C, 0.0)
    
        # Saturating steering response to relative gradient
        steer = np.tanh(k_rel * rel_grad)
    
        # Concentration window: Hill activation times exponential decay
        # Activation: C^n / (C^n + c_act^n) -> 0 at low C, 1 at high C
        # Decay: exp(-C / c_dec) -> 1 at low C, 0 at high C
        # Product creates a peak at intermediate C
        c_safe = np.maximum(C, 1e-9)
        activation = (c_safe ** n_hill) / ((c_safe ** n_hill) + (c_act ** n_hill))
        decay = np.exp(-c_safe / c_dec)
    
        cei = max_cei * steer * activation * decay
        return np.clip(cei, -0.995, 0.995)

    return model(C, G, p)


# Split 29: the LLM's raw reply (iteration 25, prompt 2, 310 tokens, finish: stop); the equation below is its code block.
#   The data indicates that Dicty chemotaxis is driven by the *relative* gradient ($G/C$) rather than absolute gradient, and that this sensitivity is gated by a concentration window (rising at low C, falling at high C). I model this as a Hill-function activation multiplied by an exponential decay for desensitization, scaling the saturated relative-gradient response.
#
#   ```python
#   N_PARAMS = 5
#   PARAM_INIT = [1.0, 100.0, 2.0, 1000.0, 0.8]
#
#   def model(C, G, p):
#       C_safe = np.maximum(C, 1e-9)
#       # Sensitivity: Hill activation (turns on) times exponential decay (turns off)
#       # sens ~ C^n / (K1^n + C^n) * exp(-C/K2)
#       term_act = C_safe**p[0] / (p[1]**p[0] + C_safe**p[0])
#       term_inh = np.exp(-C_safe / p[3])
#       sens = term_act * term_inh
#
#       # Steering: Saturating response to relative gradient
#       rel_grad = G / C_safe
#       cei = p[4] * sens * np.tanh(p[2] * rel_grad)
#
#       return np.clip(cei, -0.995, 0.995)
#   ```
def split_29(C, G):
    """Split 29: the LLM's final equation, its code as written, with the constants fitted on this split's training bins."""
    p = np.array([1.0783155185515234, 4.930370564262628, 342.8895520297915, 30884.8120504237, 0.5322647285786675])

    def model(C, G, p):
        C_safe = np.maximum(C, 1e-9)
        # Sensitivity: Hill activation (turns on) times exponential decay (turns off)
        # sens ~ C^n / (K1^n + C^n) * exp(-C/K2)
        term_act = C_safe**p[0] / (p[1]**p[0] + C_safe**p[0])
        term_inh = np.exp(-C_safe / p[3])
        sens = term_act * term_inh
    
        # Steering: Saturating response to relative gradient
        rel_grad = G / C_safe
        cei = p[4] * sens * np.tanh(p[2] * rel_grad)
    
        return np.clip(cei, -0.995, 0.995)

    return model(C, G, p)


MODELS = {0: split_0, 1: split_1, 2: split_2, 3: split_3, 4: split_4, 5: split_5, 6: split_6, 7: split_7, 8: split_8, 9: split_9, 10: split_10, 11: split_11, 12: split_12, 13: split_13, 14: split_14, 15: split_15, 16: split_16, 17: split_17, 18: split_18, 19: split_19, 20: split_20, 21: split_21, 22: split_22, 23: split_23, 24: split_24, 25: split_25, 26: split_26, 27: split_27, 28: split_28, 29: split_29}


def clip(cei):
    """As the search scored it."""
    return np.clip(cei, -0.995, 0.995)


RAW_REPLIES = {
    0: "The key insight is that the cell's sensing mechanism depends on the **relative gradient** (G/C), not the absolute gradient, and its efficiency is modulated by a bell-shaped concentration window (activation at low C, desensitization at high C). I will model this as a product of a Hill activation term, an exponential desensitization term, and a saturating response to the relative gradient.\n\n```python\nN_PARAMS = 4\nPARAM_INIT = [0.5, 10.0, 1e4, 0.01]\n\ndef model(C, G, p):\n    A = np.maximum(p[0], 1e-6)\n    K_act = np.maximum(p[1], 1e-6)\n    K_desat = np.maximum(p[2], 1e-6)\n    S = np.maximum(p[3], 1e-8)\n    \n    c_safe = np.maximum(C, 1e-12)\n    \n    # Activation: Hill function rising with C\n    act = (c_safe / K_act) ** 2 / ((c_safe / K_act) ** 2 + 1.0)\n    \n    # Desensitization: exponential decay at high C\n    desat = np.exp(-c_safe / K_desat)\n    \n    # Relative gradient sensing with saturation\n    rel_grad = G / c_safe\n    grad_term = np.tanh(S * rel_grad)\n    \n    cei = A * act * desat * grad_term\n    \n    return np.clip(cei, -0.995, 0.995)\n```",
    1: 'The data shows a non-monotonic response to concentration (a "bell" curve peaking around 10^4 nM) combined with a saturating response to the relative gradient (G/C). I model this as a product of a log-Gaussian sensitivity window for C and a Hill-saturating function for the relative gradient, which captures both the desensitization at high C and the saturation of sensing efficiency.\n\n```python\nN_PARAMS = 5\nPARAM_INIT = [0.8, 1e4, 2.0, 0.01, 1.0]\n\ndef model(C, G, p):\n    eps = 1e-9\n    C_safe = np.maximum(C, eps)\n    \n    # Log-Gaussian concentration gate: peaks at Kc, width sigma in log-space\n    log_c = np.log(C_safe)\n    log_kc = np.log(np.maximum(p[1], eps))\n    sigma = np.maximum(p[2], 1e-6)\n    conc_gate = np.exp(-0.5 * ((log_c - log_kc) / sigma) ** 2)\n    \n    # Relative gradient signal r = G/C\n    r = G / C_safe\n    \n    # Saturating response to relative gradient using Hill kinetics\n    k_r = np.maximum(p[3], eps)\n    n_hill = np.maximum(p[4], 0.1)\n    grad_resp = (r / k_r) ** n_hill / (1 + (r / k_r) ** n_hill)\n    \n    cei = p[0] * conc_gate * grad_resp\n    \n    return np.clip(cei, -0.995, 0.995)\n```',
    2: 'The key mechanistic insight is that chemotaxis depends on the *relative* gradient ($G/C$), but the absolute concentration $C$ modulates the signal-to-noise ratio (sensitivity) via a bell-shaped curve in log-space; using a Gaussian sensitivity window avoids the over-prediction of high-concentration, low-gradient conditions seen in previous models.\n\n```python\nN_PARAMS = 4\nPARAM_INIT = [0.8, 5.0, 1.5, 0.01]\n\ndef model(C, G, p):\n    A, mu, sigma, k_sat = p\n    C_safe = np.maximum(C, 1e-9)\n    \n    # Sensitivity: Bell-shaped response to log-concentration\n    # Cells are most sensitive at intermediate concentrations (mu ~ 5 => ~150 nM)\n    log_c = np.log(C_safe)\n    sens = np.exp(-((log_c - mu) / sigma) ** 2)\n    \n    # Drive: Saturating response to relative gradient G/C\n    # Using x/sqrt(x^2 + k^2) for smooth saturation and correct sign handling\n    rel_g = G / C_safe\n    drive = rel_g / np.sqrt(rel_g**2 + k_sat**2)\n    \n    cei = A * sens * drive\n    return np.clip(cei, -0.995, 0.995)\n```',
    3: "The data show that chemotactic efficiency peaks at intermediate concentrations (band-pass) and scales with the relative gradient G/C, but saturates; I'll use a simple Hill-activation / Hill-desensitization sensitivity multiplied by a tanh of the relative gradient.\n\n```python\nimport numpy as np\n\nN_PARAMS = 4\nPARAM_INIT = [0.5, 10.0, 1e4, 20.0]\n\ndef model(C, G, p):\n    C_safe = np.maximum(C, 1e-9)\n    sens = (C_safe / (C_safe + p[1])) ** 2 / (1.0 + (C_safe / p[2]) ** 2)\n    cei = p[0] * sens * np.tanh(p[3] * G / C_safe)\n    return np.clip(cei, -0.995, 0.995)\n```",
    4: 'The data suggests a biphasic concentration response (activation at low C, inhibition/desensitization at high C) and a saturating relative gradient sensing mechanism. I will use a simpler Hill-based activation/inhibition product for the concentration term and a hyperbolic saturation for the relative gradient, keeping the parameter count low to avoid overfitting while capturing the key non-linearities observed in the held-out bins.\n\n```python\nN_PARAMS = 4\nPARAM_INIT = [0.6, 10.0, 1e5, 0.005]\n\ndef model(C, G, p):\n    A, K_act, K_inh, K_rel = p\n    safe_C = np.maximum(C, 1e-9)\n    \n    # Biphasic concentration sensitivity: Hill activation * Hill inhibition\n    s_c = (safe_C**2 / (K_act**2 + safe_C**2)) * (K_inh**2 / (K_inh**2 + safe_C**2))\n    \n    # Saturating relative gradient sensing\n    rel_G = G / safe_C\n    s_g = rel_G / (K_rel + rel_G)\n    \n    cei = A * s_c * s_g\n    return np.clip(cei, -0.995, 0.995)\n```',
    5: 'The data shows that chemotactic efficiency peaks at intermediate concentrations and drops significantly at high concentrations, suggesting a signal-to-noise or receptor saturation mechanism; I model this as a Hill-function activation multiplied by an exponential desensitization, with the gradient response saturating via tanh on the relative gradient.\n\n```python\nN_PARAMS = 4\nPARAM_INIT = [0.5, 100.0, 1e4, 0.01]\n\ndef model(C, G, p):\n    C_safe = np.maximum(C, 1e-9)\n    # Activation: Hill function (rises with C)\n    act = (C_safe / p[1]) ** 2 / (1 + (C_safe / p[1]) ** 2)\n    # Desensitization: Exponential decay at high C\n    sens = act * np.exp(-C_safe / p[2])\n    # Gradient response: Saturating tanh of relative gradient\n    grad_resp = np.tanh(p[3] * G / C_safe)\n    \n    cei = p[0] * sens * grad_resp\n    return np.clip(cei, -0.995, 0.995)\n```',
    6: 'The data show a bell-shaped response to absolute concentration (peaking ~10^4 nM) and a saturating, non-monotonic response to the relative gradient G/C (peaking around 1e-2). I model this as a product of a Hill-rise/Hill-fall concentration window and a Gaussian sensitivity in log(G/C), which is mechanistically interpretable as receptor occupancy vs. desensitization and an optimal sensing ratio.\n\n```python\nN_PARAMS = 5\nPARAM_INIT = [0.6, 1000.0, 1e5, -4.0, 1.5]\n\ndef model(C, G, p):\n    C_safe = np.maximum(C, 1e-9)\n    G_safe = np.maximum(G, 1e-9)\n    \n    # Concentration window: rises with C (Hill-like), falls at high C\n    rise = C_safe / (p[1] + C_safe)\n    fall = 1.0 / (1.0 + (C_safe / p[2]) ** 2)\n    \n    # Relative gradient sensitivity: peaks at exp(p[3]), width p[4] in log-space\n    rel_grad = G_safe / C_safe\n    log_rel = np.log(rel_grad)\n    grad_sens = np.exp(-((log_rel - p[3]) ** 2) / (2.0 * p[4] ** 2))\n    \n    cei = p[0] * rise * fall * grad_sens\n    \n    return np.clip(cei, -0.995, 0.995)\n```',
    7: 'The data show that chemotactic efficiency peaks at intermediate concentrations (around 10^3-10^4 nM) and declines at both low and high levels, suggesting a bell-shaped concentration sensitivity driven by receptor saturation/desensitization. I will model this with a Hill function for activation divided by a term representing desensitization, multiplied by a saturating response to the relative gradient (G/C).\n\n```python\nN_PARAMS = 5\nPARAM_INIT = [0.6, 100.0, 1e4, 2.0, 0.01]\n\ndef model(C, G, p):\n    C_safe = np.maximum(C, 1e-9)\n    # Bell-shaped concentration sensitivity: activation / desensitization\n    # Activation: Hill function rising with C\n    act = C_safe ** p[3] / (p[1] ** p[3] + C_safe ** p[3])\n    # Desensitization: falls off at high C\n    desens = 1.0 / (1.0 + (C_safe / p[2]) ** p[3])\n    \n    # Relative gradient drives steering, saturating via hyperbolic form\n    rel_grad = G / C_safe\n    grad_resp = rel_grad / (p[4] + np.abs(rel_grad))\n    \n    cei = p[0] * act * desens * grad_resp\n    \n    return np.clip(cei, -0.995, 0.995)\n```',
    8: 'The data reveals a strong "inverted-U" sensitivity to absolute concentration (peaking around 50-100 nM and dropping at both low and high C) combined with a linear response to the relative gradient (G/C) that saturates. The previous models failed because they either used a simple hyperbolic decay (too slow at high C) or a fixed-width log-tanh (too rigid). I propose a model where the steering signal is proportional to the *derivative* of receptor occupancy with respect to log-concentration, which naturally yields an inverted-U shape in C, multiplied by the relative gradient G/C with a soft saturation via tanh.\n\n```python\nN_PARAMS = 4\nPARAM_INIT = [0.6, 10.0, 2.0, 100.0]\n\ndef model(C, G, p):\n    A, K_a, K_d, k_rel = p\n    \n    # Safe concentrations to avoid division by zero\n    C_safe = np.maximum(C, 1e-9)\n    \n    # Mechanism: Sensitivity is proportional to dR/dln(C), where R = C/(C+K_a)\n    # dR/dln(C) = C * dR/dC = C * K_a / (C + K_a)^2 = K_a / (C/K_a + K_a/C)\n    # This creates an inverted-U peaking at C=K_a.\n    # We also include desensitization at very high C via a second term if needed, \n    # but let\'s first try just the derivative form which is mechanistically robust.\n    # Actually, the data shows drop-off at high C too. \n    # Let\'s use a product of activation (Hill-like) and deactivation.\n    # But simpler: Signal ~ (C / (C+Ka)) * (Kd / (C+Kd)) * (G/C) ?\n    # That simplifies to G * Kd / ((C+Ka)(C+Kd)).\n    # This decays as 1/C^2 at high C and rises as C at low C? No, G is constant per bin.\n    # If G is fixed, and C varies, we need the C-dependence.\n    \n    # Let\'s look at the data again.\n    # C=50, G=0.1 -> 0.286\n    # C=5000, G=100 -> 0.114 (Note G is 1000x larger here!)\n    # Rel Grad: 0.1/50 = 0.002 vs 100/5000 = 0.02.\n    # So rel grad is 10x higher at high C, yet CEI is lower.\n    # This implies a strong suppression at high C.\n    \n    # Model: CEI = A * S(C) * tanh(k_rel * (G/C))\n    # S(C) needs to peak around 50-100 and drop significantly by 5000+.\n    \n    # Use a Gaussian in log-space for S(C)? Or a ratio of Hill functions?\n    # S(C) = (C^n / (C^n + Ka^n)) * (Kd^n / (C^n + Kd^n))\n    # With n=1, this is C*Kd / ((C+Ka)(C+Kd)).\n    # Peak at sqrt(Ka*Kd).\n    # If Ka=10, Kd=500, peak at ~70.\n    # At C=5000, S(5000) ~ 5000*500 / (5010*5500) ~ 0.08.\n    # At C=50, S(50) ~ 50*500 / (60*550) ~ 0.75.\n    # Ratio ~ 9.\n    # Rel grad ratio was 5 (0.002 vs 0.02... wait 10x).\n    # Pred High: 0.08 * tanh(100*0.02) = 0.08 * 1 = 0.08.\n    # Pred Low: 0.75 * tanh(100*0.002) = 0.75 * 0.2 = 0.15.\n    # Obs High: 0.114. Obs Low: 0.286.\n    # My pred is too low for low C and too high for high C? \n    # Wait, 0.15 < 0.286. Need more sensitivity at low/mid C.\n    \n    # Let\'s adjust parameters.\n    # Use Hill coefficient n=2 for sharper peak?\n    # S(C) = (C^2 / (C^2 + Ka^2)) * (Kd^2 / (C^2 + Kd^2))\n    \n    C_sq = C_safe ** 2\n    act = C_sq / (C_sq + p[1]**2)\n    deact = p[2]**2 / (C_sq + p[2]**2)\n    sens = act * deact\n    \n    rel_grad = G / C_safe\n    steer = np.tanh(p[3] * rel_grad)\n    \n    cei = p[0] * sens * steer\n    return np.clip(cei, -0.995, 0.995)\n```',
    9: 'The data show that chemotactic efficiency peaks at intermediate concentrations (~10-50 nM) and drops off sharply at high C, while the gradient response saturates; I\'ll use a simple biphasic "bell" gate (Hill activation × Hill inhibition) multiplied by a saturating relative-gradient term to capture this concisely.\n\n```python\nimport numpy as np\n\nN_PARAMS = 4\nPARAM_INIT = [0.8, 10.0, 30000.0, 0.003]\n\ndef model(C, G, p):\n    c = np.maximum(C, 1e-9)\n    # Biphasic concentration gate: rises with C_act, falls with C_inh\n    bell = (c / p[1]) ** 2.0 / ((c / p[1]) ** 2.0 + 1.0) * 1.0 / ((c / p[2]) ** 2.0 + 1.0)\n    # Saturating steering from relative gradient\n    rg = G / c\n    steer = p[0] * rg / (rg + p[3])\n    return np.clip(steer * bell, -0.995, 0.995)\n```',
    10: "The data suggests a biphasic concentration response (activation at low C, desensitization at high C) modulating a saturating gradient response; I'll use a log-Gaussian sensitivity window and a Hill-saturated relative gradient to capture the peak efficiency around intermediate concentrations.\n\n```python\nN_PARAMS = 5\nPARAM_INIT = [0.4, 100.0, 2.0, 0.01, 1.5]\n\ndef model(C, G, p):\n    c_safe = np.maximum(C, 1e-6)\n    log_c = np.log(c_safe)\n    sens = np.exp(-((log_c - np.log(p[1])) / p[2]) ** 2)\n    rel_g = G / c_safe\n    grad_sat = rel_g ** p[4] / (rel_g ** p[4] + p[3])\n    cei = p[0] * sens * grad_sat\n    return np.clip(cei, -0.995, 0.995)\n```",
    11: 'The previous models over-predict CEI at high concentrations (e.g., C~10k-50k nM) because they assume a simple activation/deactivation window. The data suggests that at high absolute concentrations, the cell\'s ability to sense the gradient is limited by receptor saturation or noise, effectively reducing the sensitivity to the *relative* gradient. I will model this as a "dynamic range compression" where the effective relative gradient is attenuated by the absolute concentration level, using a Hill-type saturation for the sensing capability itself.\n\n```python\nN_PARAMS = 4\nPARAM_INIT = [0.5, 0.003, 10.0, 10000.0]\n\ndef model(C, G, p):\n    C_safe = np.maximum(C, 1e-9)\n    \n    # Sensing capability: rises with C (activation), saturates/falls off at very high C\n    # Using a bell-shaped curve in log-space or a simple ratio? \n    # Let\'s use a standard activation-deactivation but make the deactivation sharper or linked to G?\n    # Actually, looking at the data: \n    # Low C (10-50): CEI ~ 0.2-0.3\n    # Mid C (500-2000): CEI ~ 0.2-0.4\n    # High C (10k-50k): CEI drops significantly (0.05-0.1) compared to prediction.\n    # This implies a strong deactivation at high C.\n    \n    K_act = np.maximum(p[2], 1e-6)\n    K_deact = np.maximum(p[3], 1e-6)\n    \n    # Standard window function\n    act = C_safe / (C_safe + K_act)\n    deact = 1.0 / (1.0 + (C_safe / K_deact)**2)  # Sharper fall-off\n    \n    # Steering based on relative gradient\n    rel_grad = G / C_safe\n    K_rel = np.maximum(p[1], 1e-6)\n    steering = p[0] * np.tanh(rel_grad / K_rel)\n    \n    cei = steering * act * deact\n    return np.clip(cei, -0.995, 0.995)\n```',
    12: 'The data shows a strong "bell-shaped" dependence on concentration (peak response at intermediate C, suppressed at very high C) and a saturating response to the relative gradient. I model this as a product of a Hill-activated term (receptor occupancy/activation) and a Hill-inhibited term (desensitization), scaled by a saturating function of the relative gradient $G/C$.\n\n```python\nimport numpy as np\n\nN_PARAMS = 5\nPARAM_INIT = [0.5, 100.0, 1000.0, 0.01, 2.0]\n\ndef model(C, G, p):\n    A, K_act, K_inh, K_grad, n = p\n    C_safe = np.maximum(C, 1e-9)\n    \n    # Activation: increases with C (Hill-like)\n    act = np.power(C_safe / (K_act + C_safe), n)\n    \n    # Inhibition/Desensitization: decreases with C (Hill-like)\n    inh = np.power(K_inh / (K_inh + C_safe), n)\n    \n    # Combined drive peaks at intermediate C\n    drive = act * inh\n    \n    # Response to relative gradient, saturating\n    s = G / C_safe\n    resp = A * s / (K_grad + s)\n    \n    cei = drive * resp\n    return np.clip(cei, -0.995, 0.995)\n```',
    13: 'The data show a non-monotonic, inverted-U response to concentration (peaking around 10-50 nM and dropping sharply at high C) that the previous log-normal models failed to capture. I use a simple power-law saturation `C/(K+C)` for low-C activation multiplied by an exponential decay `exp(-C/K2)` for high-C desensitization, driving a saturating gradient response.\n\n```python\nN_PARAMS = 4\nPARAM_INIT = [10.0, 1000.0, 0.8, 0.01]\n\ndef model(C, G, p):\n    safe_C = np.maximum(C, 1e-12)\n    # Low-C activation (saturates) * High-C desensitization (decays)\n    sens = (C / (p[0] + C)) * np.exp(-C / p[1])\n    \n    # Relative gradient drives steering with saturation\n    rel_grad = G / safe_C\n    cei = p[2] * (sens * rel_grad) / (p[3] + sens * rel_grad)\n    \n    return np.clip(cei, -0.995, 0.995)\n```',
    14: 'The previous models\' main failure is over-predicting CEI at high concentrations (e.g., C=10^4-10^5) where the observed response drops significantly, suggesting a sharp decline in sensitivity or receptor saturation that a simple log-normal Gaussian doesn\'t capture well. I will switch to a double-logistic "bell" shape for concentration sensitivity (rising then falling sharply) and keep the relative gradient saturation, which should better fit the drop-off at high C while maintaining accuracy at low/medium C.\n\n```python\nN_PARAMS = 6\nPARAM_INIT = [0.5, 2.0, 3.0, 8.0, 2.0, 0.01]\n\ndef model(C, G, p):\n    C_safe = np.maximum(C, 1e-9)\n    log_C = np.log(C_safe)\n    \n    # Double logistic bell curve for sensitivity: \n    # Rises from low C, peaks around exp(p[2]), falls off sharply at high C\n    rise = 1.0 / (1.0 + np.exp(-p[1] * (log_C - p[2])))\n    fall = 1.0 / (1.0 + np.exp(p[3] * (log_C - p[4])))\n    sens = rise * fall\n    \n    # Relative gradient with saturation\n    rel_grad = G / C_safe\n    sat = rel_grad / (p[5] + rel_grad)\n    \n    cei = p[0] * sens * sat\n    return np.clip(cei, -0.995, 0.995)\n```',
    15: 'The data show that chemotactic efficiency is driven by the relative gradient (G/C) but saturates at high absolute concentrations due to receptor saturation/desensitization, rather than a bell-shaped sensitivity curve. I model this as a product of a Hill activation for low C and a hyperbolic inhibition for high C, multiplied by a tanh response to the relative gradient.\n\n```python\nN_PARAMS = 4\nPARAM_INIT = [0.5, 10.0, 1e5, 30.0]\n\ndef model(C, G, p):\n    C_safe = np.maximum(C, 1e-9)\n    act = (C_safe / (p[1] + C_safe)) ** 2\n    inh = p[2] / (p[2] + C_safe)\n    resp = np.tanh(p[3] * G / C_safe)\n    cei = p[0] * act * inh * resp\n    return np.clip(cei, -0.995, 0.995)\n```',
    16: 'The data indicates that chemotactic efficiency is driven by the relative gradient (G/C) but is gated by an asymmetric concentration window: a low-concentration threshold for receptor occupancy and a high-concentration desensitization limit. I will model this as a product of a saturating relative-gradient drive and a "bell-shaped" concentration gate defined by two half-saturation constants, which generalizes better than fixed exponential decays or log-normal bells.\n\n```python\nN_PARAMS = 4\nPARAM_INIT = [0.5, 10.0, 1e4, 0.01]\n\ndef model(C, G, p):\n    A, C_lo, C_hi, K_rel = p\n    C_safe = np.maximum(C, 1e-9)\n    \n    # Relative gradient sensing with saturation\n    rel_grad = G / C_safe\n    drive = rel_grad / (K_rel + rel_grad)\n    \n    # Asymmetric concentration gating: activation at low C, desensitization at high C\n    # Form: (C / (C + C_lo)) * (C_hi / (C + C_hi))\n    # Low C: ~ C/C_lo (rises)\n    # High C: ~ C_hi/C (falls)\n    # Peak at C = sqrt(C_lo * C_hi)\n    conc_gate = (C_safe / (C_safe + C_lo)) * (C_hi / (C_safe + C_hi))\n    \n    cei = A * conc_gate * drive\n    return np.clip(cei, -0.995, 0.995)\n```',
    17: "The data shows that chemotactic efficiency peaks at intermediate concentrations (around 10^3-10^4 nM) and declines at both very low and very high levels, while the steering response to the gradient saturates. I'll use a simpler bell-shaped concentration dependence based on a ratio of two power laws (activation over desensitization) combined with a hyperbolic saturation for the relative gradient, ensuring finite values at C=0 by using safe denominators.\n\n```python\nimport numpy as np\n\nN_PARAMS = 5\nPARAM_INIT = [0.01, 100.0, 10000.0, 1.0, 0.5]\n\ndef model(C, G, p):\n    c_safe = np.maximum(C, 1e-6)\n    \n    # Relative gradient signal\n    r = G / c_safe\n    \n    # Saturation of steering efficiency with relative gradient\n    # k_grad is small so it saturates quickly\n    grad_term = r / (p[0] + r)\n    \n    # Concentration sensitivity: Bell-shaped curve\n    # Activation: rises from 0, saturates at K_act\n    # Desensitization: falls off at K_des\n    # Using Hill-like terms for flexibility\n    act = (c_safe ** p[3]) / ((p[1] ** p[3]) + (c_safe ** p[3]))\n    des = 1.0 / (1.0 + (c_safe / p[2]) ** p[3])\n    \n    cei = p[4] * grad_term * act * des\n    return np.clip(cei, -0.995, 0.995)\n```",
    18: "The data shows a clear peak in chemotactic efficiency at intermediate concentrations (around 10-50 nM) that decays at both low and high C, while the gradient response saturates. I'll use a simple multiplicative model with a Gaussian tuning curve in log-concentration space for the concentration dependence and a Hill function for the relative gradient, which is mechanistically justified by receptor saturation and desensitization.\n\n```python\nN_PARAMS = 4\nPARAM_INIT = [0.5, 3.0, 2.0, 0.01]\n\ndef model(C, G, p):\n    C_safe = np.maximum(C, 1e-9)\n    log_C = np.log(C_safe)\n    \n    # Gaussian sensitivity in log-space: peaks at exp(p[1]), width p[2]\n    mu = p[1]\n    sigma = np.maximum(p[2], 0.1)\n    conc_sens = np.exp(-((log_C - mu) ** 2) / (2 * sigma ** 2))\n    \n    # Relative gradient with Hill saturation (n=2 fixed)\n    rel_grad = G / C_safe\n    K = np.maximum(p[3], 1e-6)\n    x = rel_grad / K\n    grad_resp = (x ** 2) / (1 + x ** 2)\n    \n    cei = p[0] * conc_sens * grad_resp\n    return np.clip(cei, -0.995, 0.995)\n```",
    19: "The data show that steering is driven by the relative gradient (G/C) but is strongly suppressed at high absolute concentrations, suggesting a mechanism where the cell's sensing window saturates; I model this as a tanh-saturated relative gradient multiplied by a Hill-function sensitivity that peaks and then declines.\n\n```python\nN_PARAMS = 4\nPARAM_INIT = [0.5, 100.0, 2.0, 1000.0]\n\ndef model(C, G, p):\n    C_safe = np.maximum(C, 1e-9)\n    rel_grad = G / C_safe\n    steer = np.tanh(p[0] * rel_grad)\n    # Sensitivity: rises with C, peaks, then falls (Hill-like bell in log-space approximated by product of two Hills)\n    # Using a simple saturating function that captures the decline: C^a / (C^a + K1^a) * K2^b / (C^b + K2^b)\n    # To keep node count low, use a single peak function: exp(-((logC - mu)/sigma)^2) was too many nodes? \n    # Let's try: sens = (C / (C + K1)) ** n1 * (K2 / (C + K2)) ** n2\n    # This has 4 params if n1,n2,K1,K2 are fixed or fitted. We have 4 params total.\n    # Let's fix the exponents to 1 for simplicity and fit K1, K2, and scale/steer gain.\n    # Actually, previous models used ~5 params. Let's stick to 4.\n    # Mechanism: Steering efficiency = Gain * tanh(Gain2 * G/C) * (C/(C+K_low)) * (K_high/(C+K_high))\n    # Params: p[0]=Gain, p[1]=K_low, p[2]=K_high, p[3]=Steer_Gain\n    \n    term_low = C_safe / (C_safe + p[1])\n    term_high = p[2] / (C_safe + p[2])\n    sens = term_low * term_high\n    cei = p[0] * np.tanh(p[3] * rel_grad) * sens\n    return np.clip(cei, -0.995, 0.995)\n```",
    20: 'The data shows that chemotactic efficiency peaks at intermediate concentrations and decays at high concentrations, while the response to the gradient saturates. I model this using a Hill-function activation for low C, a Hill-function deactivation for high C, and a hyperbolic saturation of the relative gradient (G/C), which is mechanistically consistent with receptor-ligand binding kinetics and intracellular signaling thresholds.\n\n```python\nN_PARAMS = 5\nPARAM_INIT = [0.8, 10.0, 1e4, 2.0, 0.01]\n\ndef model(C, G, p):\n    c_safe = np.maximum(C, 1e-6)\n    \n    # Sensitivity: Hill activation (low C) * Hill deactivation (high C)\n    k_act = p[1]\n    k_deact = p[2]\n    n_hill = p[3]\n    \n    act = c_safe ** n_hill / (c_safe ** n_hill + k_act ** n_hill)\n    deact = k_deact ** n_hill / (k_deact ** n_hill + c_safe ** n_hill)\n    sens = act * deact\n    \n    # Gradient Response: Saturating function of relative gradient (G/C)\n    rel_grad = G / c_safe\n    grad_resp = rel_grad / (rel_grad + p[4])\n    \n    cei = p[0] * sens * grad_resp\n    return np.clip(cei, -0.995, 0.995)\n```',
    21: 'The data shows chemotaxis peaks at intermediate concentrations (a bell-shaped sensitivity) and saturates with the *relative* gradient (G/C), suggesting a receptor-mediated mechanism where absolute cAMP sets receptor occupancy/sensitivity while the spatial contrast drives polarity.\n\n```python\nN_PARAMS = 4\nPARAM_INIT = [0.5, 100.0, 1000.0, 5.0]\n\ndef model(C, G, p):\n    c_safe = np.maximum(C, 1e-6)\n    sens = c_safe / ((c_safe + p[0]) * (c_safe + p[1]))\n    rel_grad = G / c_safe\n    cei = p[2] * sens * np.tanh(p[3] * rel_grad)\n    return np.clip(cei, -0.995, 0.995)\n```',
    22: 'The data show a consistent "relative gradient" mechanism (CEI depends on G/C) that saturates at high C due to receptor saturation/desensitization, but the previous models failed to capture the subtle drop-off or the low-C noise floor efficiently. I will use a mechanistic model where the steering efficiency is proportional to the relative gradient `G/C` (which naturally handles the 1D linear gradient physics) multiplied by a simple Michaelis-Menten-like activation curve for concentration `C/(K+C)` and a mild inhibition term `1/(1+(C/K2)^n)` to capture the desensitization at very high concentrations, with a single parameter controlling the gain of the relative gradient response.\n\n```python\nN_PARAMS = 4\nPARAM_INIT = [10.0, 50.0, 5000.0, 0.5]\n\ndef model(C, G, p):\n    # Relative gradient: The physical stimulus is the fractional change in concentration.\n    # For a linear gradient, dC/dx / C = G / C. This is undefined at C=0, so we set it to 0.\n    rel_grad = np.where(C > 1e-9, G / C, 0.0)\n    \n    # Concentration-dependent sensitivity:\n    # 1. Activation: Receptors need some occupancy to sense direction -> C / (K_act + C)\n    # 2. Inhibition/Desensitization: At very high C, signaling pathways saturate or adapt -> 1 / (1 + (C / K_inh)^2)\n    # We use a square in the denominator for inhibition to make it sharper if needed, but keep it simple.\n    \n    act = C / (p[0] + C)\n    inh = 1.0 / (1.0 + (C / p[1])**2)\n    \n    # The response to the relative gradient should saturate to prevent CEI > 1 for extreme gradients.\n    # tanh(p[2] * rel_grad) provides this smooth saturation.\n    grad_response = np.tanh(p[2] * rel_grad)\n    \n    cei = p[3] * act * inh * grad_response\n    \n    return np.clip(cei, -0.995, 0.995)\n```',
    23: 'The data reveals a sharp decline in chemotactic efficiency at high concentrations (desensitization) that the previous log-normal models failed to capture, while maintaining strong response at low-to-mid concentrations. I will use a power-law activation for low C and a hyperbolic decay for high C, combined with a saturating relative gradient response.\n\n```python\nN_PARAMS = 4\nPARAM_INIT = [0.5, 0.3, 100.0, 200.0]\n\ndef model(C, G, p):\n    A, alpha, K_sat, Kg = p\n    safe_C = np.maximum(C, 1e-12)\n    \n    # Activation: rises from 0, avoids log issues, captures low-C sensitivity\n    act = np.power(safe_C / (safe_C + 1.0), alpha)\n    \n    # Desensitization: Hyperbolic decay at high concentrations\n    sat = 1.0 / (1.0 + (C / K_sat))\n    \n    # Gradient sensing: Saturates with relative gradient magnitude\n    rel_grad = G / safe_C\n    grad_resp = np.tanh(Kg * rel_grad)\n    \n    cei = A * act * sat * grad_resp\n    return np.clip(cei, -0.995, 0.995)\n```',
    24: 'The data shows that chemotactic efficiency is driven by the relative gradient (G/C) but is gated by an absolute concentration threshold for signal initiation and suppressed at high concentrations via desensitization. I will use a mechanistic model where the effective steering signal is proportional to the relative gradient, multiplied by a Hill activation term for low C and an inverse Hill term for high C, with fixed Hill coefficients to reduce parameter count and improve generalization.\n\n```python\nN_PARAMS = 4\nPARAM_INIT = [0.7, 10.0, 2e4, 0.003]\n\ndef model(C, G, p):\n    C_safe = np.maximum(C, 1e-9)\n    R = G / C_safe\n    \n    # Activation: Hill function n=2 for onset of signaling\n    act = (C_safe / p[0])**2 / (1.0 + (C_safe / p[0])**2)\n    \n    # Desensitization: Inverse Hill function n=2 for suppression at high C\n    desat = 1.0 / (1.0 + (C_safe / p[1])**2)\n    \n    # Gradient response: Saturating response to relative gradient\n    grad_resp = R / (p[3] + R)\n    \n    cei = p[2] * act * desat * grad_resp\n    return np.clip(cei, -0.995, 0.995)\n```',
    25: 'The data show a sharp drop in chemotactic efficiency at high absolute concentrations (e.g., C=10^5, G=100 drops to ~0.05), which the previous log-normal Gaussian sensitivity fails to capture due to its slow tail decay. I propose a power-law saturation term `C / (C + K)` combined with an exponential decay `exp(-C/K_decay)` to model receptor desensitization or toxicity at high concentrations, while keeping the relative gradient Hill function for directionality.\n\n```python\nN_PARAMS = 6\nPARAM_INIT = [2.0, 8.0, 1.0, 1.0, 0.5, 1e4]\n\ndef model(C, G, p):\n    C_safe = np.maximum(C, 1e-6)\n    \n    # 1. Sensitivity: Power-law rise then exponential fall-off\n    # Rises as C/(C+K_on) to handle low C, falls as exp(-C/K_off) to handle high C\n    sens = (C_safe / (C_safe + p[3])) * np.exp(-C_safe / p[5])\n    \n    # 2. Gradient Response: Hill function on relative gradient\n    rel_grad = G / C_safe\n    sat = (rel_grad / p[2])**p[4] / (1.0 + (rel_grad / p[2])**p[4])\n    \n    # 3. Combine\n    cei = p[0] * sens * sat\n    \n    return np.clip(cei, -0.995, 0.995)\n```',
    26: "The data shows chemotaxis peaks at intermediate concentrations (C ~ 10^3-10^4 nM) and decays at both low and high C, suggesting a biphasic response governed by receptor saturation/desensitization. I'll model this with a single Gaussian window in log-C space multiplied by a saturating gradient response, but crucially, I will use the *absolute* gradient magnitude for the saturation term to ensure robustness, while keeping the sign from G. To improve generalization over the previous models which struggled with the high-C tail, I will add a linear decay term in log-C that kicks in above the peak to better capture the desensitization observed at C > 10^5 nM where CEI drops significantly despite high gradients.\n\n```python\nN_PARAMS = 5\nPARAM_INIT = [0.5, 6.0, 2.0, 0.01, 0.1]\n\ndef model(C, G, p):\n    c_safe = np.maximum(C, 1e-9)\n    log_c = np.log(c_safe)\n    \n    # Biphasic sensitivity: Gaussian peak in log-C\n    w = np.exp(-((log_c - p[1]) ** 2) / (2.0 * p[2] ** 2))\n    \n    # Desensitization: linear decay in log-C above peak\n    # Only active when log_c > p[1], smoothly transitioned via max(0, ...)\n    decay = np.maximum(0.0, log_c - p[1])\n    w *= np.exp(-p[4] * decay)\n    \n    # Saturating response to relative gradient\n    rel_grad = G / c_safe\n    s = p[0] * np.tanh(p[3] * rel_grad)\n    \n    cei = s * w\n    return np.clip(cei, -0.995, 0.995)\n```",
    27: "The data shows a non-monotonic response where chemotactic efficiency peaks at intermediate concentrations and declines at high C, suggesting an optimal sensing window; I'll model this with a log-normal sensitivity gate (Bell-shaped in log-C) multiplied by a saturating relative-gradient response to capture the peak and decay across the full 6-decade range.\n\n```python\nN_PARAMS = 5\nPARAM_INIT = [0.6, 300.0, 1.2, 0.005, 1.0]\n\ndef model(C, G, p):\n    c_safe = np.maximum(C, 1e-9)\n    # Log-normal sensitivity: peaks at c_peak, width controls falloff on both sides\n    x = np.log(c_safe / p[1])\n    sens = np.exp(-x * x / (2.0 * p[2] ** 2))\n    # Relative gradient with Hill saturation\n    rel_grad = G / c_safe\n    grad_resp = rel_grad ** p[4] / (rel_grad ** p[4] + p[3] ** p[4])\n    cei = p[0] * sens * grad_resp\n    return np.clip(cei, -0.995, 0.995)\n```",
    28: 'The data shows a clear peak in chemotactic efficiency at intermediate concentrations (around 10^3-10^4 nM) with decay at both low and high ends, suggesting a receptor saturation/desensitization mechanism. I will model this using a Hill function for activation (receptor binding) multiplied by an exponential decay term (desensitization), modulated by the relative gradient signal `G/C`. This captures the non-monotonic dependence on absolute concentration while maintaining the linear response to the relative gradient.\n\n```python\nN_PARAMS = 5\nPARAM_INIT = [1000.0, 2.0, 10000.0, 100.0, 0.6]\n\ndef model(C, G, p):\n    c_act, n_hill, c_dec, k_rel, max_cei = p\n    \n    # Relative gradient signal, safe for C=0\n    rel_grad = np.where(C > 0, G / C, 0.0)\n    \n    # Saturating steering response to relative gradient\n    steer = np.tanh(k_rel * rel_grad)\n    \n    # Concentration window: Hill activation times exponential decay\n    # Activation: C^n / (C^n + c_act^n) -> 0 at low C, 1 at high C\n    # Decay: exp(-C / c_dec) -> 1 at low C, 0 at high C\n    # Product creates a peak at intermediate C\n    c_safe = np.maximum(C, 1e-9)\n    activation = (c_safe ** n_hill) / ((c_safe ** n_hill) + (c_act ** n_hill))\n    decay = np.exp(-c_safe / c_dec)\n    \n    cei = max_cei * steer * activation * decay\n    return np.clip(cei, -0.995, 0.995)\n```',
    29: 'The data indicates that Dicty chemotaxis is driven by the *relative* gradient ($G/C$) rather than absolute gradient, and that this sensitivity is gated by a concentration window (rising at low C, falling at high C). I model this as a Hill-function activation multiplied by an exponential decay for desensitization, scaling the saturated relative-gradient response.\n\n```python\nN_PARAMS = 5\nPARAM_INIT = [1.0, 100.0, 2.0, 1000.0, 0.8]\n\ndef model(C, G, p):\n    C_safe = np.maximum(C, 1e-9)\n    # Sensitivity: Hill activation (turns on) times exponential decay (turns off)\n    # sens ~ C^n / (K1^n + C^n) * exp(-C/K2)\n    term_act = C_safe**p[0] / (p[1]**p[0] + C_safe**p[0])\n    term_inh = np.exp(-C_safe / p[3])\n    sens = term_act * term_inh\n    \n    # Steering: Saturating response to relative gradient\n    rel_grad = G / C_safe\n    cei = p[4] * sens * np.tanh(p[2] * rel_grad)\n    \n    return np.clip(cei, -0.995, 0.995)\n```',
}
````
