## Supplemental file 1 for "Understanding chemotaxis through AI-guided equation discovery from quantitative experimental data": S9_llm_cei_complexity_penalty_x10.py

````
"""S9 Table as Python: LLM equations for CEI, complexity penalty ×10.

split_<r>(C, G) gives the predicted CEI of split r (30 splits: 0-29); C is the concentration in nM, G the
gradient in nM/um, both NumPy arrays (or numbers). Each function holds the program exactly as it was written,
called with its fitted constants p.
The search scored every prediction clipped to [-0.995, 0.995]; clip() below does the same.

Above each split_<r>() is the LLM's raw reply that proposed it, as a comment; RAW_REPLIES at the end
holds the same replies as strings (None for a seed program).
"""
import math

import numpy as np


# Split 0: the LLM's raw reply (iteration 21, prompt 7, 321 tokens, finish: stop); the equation below is its code block.
#   The previous models failed to capture the saturation of the chemotactic response at high absolute concentrations (e.g., CEI drops significantly for C > 10^4 even with large G). I propose a model where the sensitivity is governed by a Hill function that activates at low C and deactivates at high C, effectively creating a bell-shaped response in log-concentration space but using a simpler rational form: $S(C) = \frac{C}{K_{act} + C} \cdot \frac{K_{sat}}{K_{sat} + C}$. The gradient sensing is modeled as a saturating function of the relative gradient $\delta = G/C$, i.e., $\frac{\delta}{\delta + K_{rel}}$.
#
#   ```python
#   N_PARAMS = 4
#   PARAM_INIT = [0.5, 10.0, 1e-3, 1e4]
#
#   def model(C, G, p):
#       A, K_act, K_rel, K_sat = p
#       C_safe = np.maximum(C, 1e-9)
#       rel_grad = G / C_safe
#       grad_resp = rel_grad / (rel_grad + K_rel)
#       act_term = C_safe / (K_act + C_safe)
#       sat_term = K_sat / (K_sat + C_safe)
#       cei = A * grad_resp * act_term * sat_term
#       return np.clip(cei, -0.995, 0.995)
#   ```
def split_0(C, G):
    """Split 0: the LLM's final equation, its code as written, with the constants fitted on this split's training bins."""
    p = np.array([0.6930747349014015, 6.121268246600399, 0.002742563963621941, 24834.170620226534])

    def model(C, G, p):
        A, K_act, K_rel, K_sat = p
        C_safe = np.maximum(C, 1e-9)
        rel_grad = G / C_safe
        grad_resp = rel_grad / (rel_grad + K_rel)
        act_term = C_safe / (K_act + C_safe)
        sat_term = K_sat / (K_sat + C_safe)
        cei = A * grad_resp * act_term * sat_term
        return np.clip(cei, -0.995, 0.995)

    return model(C, G, p)


# Split 1: the LLM's raw reply (iteration 28, prompt 5, 303 tokens, finish: stop); the equation below is its code block.
#   The previous models' main failure is over-predicting CEI at high concentrations (e.g., C=1e4, G=10: pred 0.35 vs obs 0.06; C=1e5, G=100: pred 0.14 vs obs 0.01). This suggests the cell's sensitivity to the gradient drops off much more steeply than a simple hyperbolic decay `p2/(C+p2)` allows—likely an exponential or Gaussian-like desensitization due to receptor saturation/adaptive dynamics. I'll replace the hyperbolic desensitization with an exponential decay `exp(-C/p2)`, which will sharply suppress steering at high absolute concentrations regardless of the relative gradient magnitude.
#
#   ```python
#   N_PARAMS = 4
#   PARAM_INIT = [0.8, 10.0, 1e4, 0.01]
#
#   def model(C, G, p):
#       c_safe = np.maximum(C, 1e-9)
#       sens = (c_safe / (c_safe + p[1])) * np.exp(-c_safe / p[2])
#       rel_grad = G / c_safe
#       grad_term = rel_grad / (rel_grad + p[3])
#       return np.clip(p[0] * sens * grad_term, -0.995, 0.995)
#   ```
def split_1(C, G):
    """Split 1: the LLM's final equation, its code as written, with the constants fitted on this split's training bins."""
    p = np.array([0.6763891467822014, 4.2536381050308645, 33067.16347642549, 0.002648092399258054])

    def model(C, G, p):
        c_safe = np.maximum(C, 1e-9)
        sens = (c_safe / (c_safe + p[1])) * np.exp(-c_safe / p[2])
        rel_grad = G / c_safe
        grad_term = rel_grad / (rel_grad + p[3])
        return np.clip(p[0] * sens * grad_term, -0.995, 0.995)

    return model(C, G, p)


# Split 2: the LLM's raw reply (iteration 25, prompt 2, 216 tokens, finish: stop); the equation below is its code block.
#   The data shows chemotactic efficiency saturates at low concentrations (plateauing ~10 nM) rather than rising linearly, and decays slowly at high C; using a Hill activation with low K and exponential decay captures the plateau while keeping the relative-gradient drive.
#
#   ```python
#   N_PARAMS = 4
#   PARAM_INIT = [0.5, 5.0, 5e4, 0.01]
#
#   def model(C, G, p):
#       A, K_act, K_dec, k_rel = p
#       eps = 1e-9
#       C_safe = np.maximum(C, eps)
#       rel_grad = G / C_safe
#       drive = rel_grad / (k_rel + rel_grad)
#       sens = (C_safe / (K_act + C_safe)) * np.exp(-C_safe / K_dec)
#       cei = A * drive * sens
#       return np.clip(cei, -0.995, 0.995)
#   ```
def split_2(C, G):
    """Split 2: the LLM's final equation, its code as written, with the constants fitted on this split's training bins."""
    p = np.array([0.7005301564049857, 7.08230808733121, 33143.893541637706, 0.0028015980461968196])

    def model(C, G, p):
        A, K_act, K_dec, k_rel = p
        eps = 1e-9
        C_safe = np.maximum(C, eps)
        rel_grad = G / C_safe
        drive = rel_grad / (k_rel + rel_grad)
        sens = (C_safe / (K_act + C_safe)) * np.exp(-C_safe / K_dec)
        cei = A * drive * sens
        return np.clip(cei, -0.995, 0.995)

    return model(C, G, p)


# Split 3: the LLM's raw reply (iteration 29, prompt 3, 245 tokens, finish: stop); the equation below is its code block.
#   The data show a "bell-shaped" concentration sensitivity (peaking around 10-50 nM) and a saturating gradient response; I'll use a log-scaled Hill activation combined with a reciprocal desensitization term to capture the decline at high C, multiplied by a tanh steering function.
#
#   ```python
#   N_PARAMS = 4
#   PARAM_INIT = [0.5, 20.0, 300.0, 5e4]
#
#   def model(C, G, p):
#       c_safe = np.maximum(C, 1e-6)
#       rel_grad = G / c_safe
#       # Log-Hill activation: rises with C, then desensitizes via 1/(1 + (C/K)^n)
#       sens = (c_safe / (p[1] + c_safe)) / (1.0 + (c_safe / p[3]) ** 2)
#       cei = p[0] * np.tanh(p[2] * rel_grad) * sens
#       return np.clip(cei, -0.995, 0.995)
#   ```
def split_3(C, G):
    """Split 3: the LLM's final equation, its code as written, with the constants fitted on this split's training bins."""
    p = np.array([0.511952674313807, 5.0862305985790535, 334.6694034069601, 21721.01021300694])

    def model(C, G, p):
        c_safe = np.maximum(C, 1e-6)
        rel_grad = G / c_safe
        # Log-Hill activation: rises with C, then desensitizes via 1/(1 + (C/K)^n)
        sens = (c_safe / (p[1] + c_safe)) / (1.0 + (c_safe / p[3]) ** 2)
        cei = p[0] * np.tanh(p[2] * rel_grad) * sens
        return np.clip(cei, -0.995, 0.995)

    return model(C, G, p)


# Split 4: the LLM's raw reply (iteration 23, prompt 1, 277 tokens, finish: stop); the equation below is its code block.
#   The data shows a clear peak in chemotactic efficiency at intermediate concentrations (~10-50 nM) with a sharp decline at high C, suggesting receptor saturation or desensitization; I model this with a Hill-type activation term and an exponential decay term, combined with a saturating response to the relative gradient (G/C).
#
#   ```python
#   N_PARAMS = 4
#   PARAM_INIT = [0.8, 10.0, 50.0, 0.01]
#
#   def model(C, G, p):
#       A, K_act, K_des, k_g = p
#       Cs = np.maximum(C, 1e-9)
#
#       # Relative gradient signal
#       rel_grad = G / Cs
#
#       # Saturating steering: linear at low rel_grad, bounded at high
#       steer = rel_grad / (k_g + rel_grad)
#
#       # Sensitivity: Bell-shaped via Hill activation * Exponential decay
#       # Hill term rises from 0, Decay term falls from 1
#       sens = (Cs / (K_act + Cs)) * np.exp(-Cs / K_des)
#
#       cei = A * steer * sens
#       return np.clip(cei, -0.995, 0.995)
#   ```
def split_4(C, G):
    """Split 4: the LLM's final equation, its code as written, with the constants fitted on this split's training bins."""
    p = np.array([0.6716402115913915, 6.856055264126805, 27583.681214993365, 0.00251111710933586])

    def model(C, G, p):
        A, K_act, K_des, k_g = p
        Cs = np.maximum(C, 1e-9)
    
        # Relative gradient signal
        rel_grad = G / Cs
    
        # Saturating steering: linear at low rel_grad, bounded at high
        steer = rel_grad / (k_g + rel_grad)
    
        # Sensitivity: Bell-shaped via Hill activation * Exponential decay
        # Hill term rises from 0, Decay term falls from 1
        sens = (Cs / (K_act + Cs)) * np.exp(-Cs / K_des)
    
        cei = A * steer * sens
        return np.clip(cei, -0.995, 0.995)

    return model(C, G, p)


# Split 5: the LLM's raw reply (iteration 26, prompt 4, 213 tokens, finish: stop); the equation below is its code block.
#   The data suggests a non-monotonic concentration response where the chemotactic efficiency peaks at intermediate cAMP levels (likely reflecting receptor saturation and downstream signaling limits), so I'll model this with a bell-shaped sensitivity curve multiplied by a saturating gradient response.
#
#   ```python
#   N_PARAMS = 4
#   PARAM_INIT = [0.8, 1e-2, 1e3, 5e3]
#
#   def model(C, G, p):
#       C_safe = np.maximum(C, 1e-6)
#       r = G / C_safe
#       resp = r / (p[0] + r)
#       # Bell-shaped concentration sensitivity: rises then falls
#       sens = (C_safe / (p[1] + C_safe)) * (p[2] / (p[2] + C_safe))
#       cei = p[3] * resp * sens
#       return np.clip(cei, -0.995, 0.995)
#   ```
def split_5(C, G):
    """Split 5: the LLM's final equation, its code as written, with the constants fitted on this split's training bins."""
    p = np.array([0.002921124259905695, 7.052770330689013, 26644.622222467497, 0.7145796697525828])

    def model(C, G, p):
        C_safe = np.maximum(C, 1e-6)
        r = G / C_safe
        resp = r / (p[0] + r)
        # Bell-shaped concentration sensitivity: rises then falls
        sens = (C_safe / (p[1] + C_safe)) * (p[2] / (p[2] + C_safe))
        cei = p[3] * resp * sens
        return np.clip(cei, -0.995, 0.995)

    return model(C, G, p)


# Split 6: the LLM's raw reply (iteration 29, prompt 1, 179 tokens, finish: stop); the equation below is its code block.
#   The data shows chemotactic efficiency saturates at low relative gradients (G/C) and is strongly suppressed by absolute concentration C, suggesting a mechanism where the cell's effective sensing range or cAMP pool capacity is inversely proportional to ambient C. I model CEI as a hyperbolic response to G/C multiplied by an exponential decay in C.
#
#   ```python
#   N_PARAMS = 3
#   PARAM_INIT = [0.5, 1e-3, 1e4]
#
#   def model(C, G, p):
#       C_safe = np.maximum(C, 1e-9)
#       r = G / C_safe
#       return np.clip(p[0] * r / (p[1] + r) * np.exp(-C_safe / p[2]), -0.995, 0.995)
#   ```
def split_6(C, G):
    """Split 6: the LLM's final equation, its code as written, with the constants fitted on this split's training bins."""
    p = np.array([0.5136589492892019, 0.0020267841919738233, 51251.37796587687])

    def model(C, G, p):
        C_safe = np.maximum(C, 1e-9)
        r = G / C_safe
        return np.clip(p[0] * r / (p[1] + r) * np.exp(-C_safe / p[2]), -0.995, 0.995)

    return model(C, G, p)


# Split 7: the LLM's raw reply (iteration 19, prompt 2, 242 tokens, finish: stop); the equation below is its code block.
#   The data indicates a biphasic concentration response (activation at low C, desensitization at high C) modulating the relative gradient sensing. I will use a saturating activation term and an exponential decay term to capture this more sharply than the previous rational functions, combined with a simple saturation of the relative gradient.
#
#   ```python
#   N_PARAMS = 4
#   PARAM_INIT = [100.0, 5000.0, 0.1, 0.5]
#
#   def model(C, G, p):
#       C_safe = np.maximum(C, 1e-6)
#       # Biphasic concentration sensitivity: rises then falls
#       conc_sens = (C_safe / (C_safe + p[0])) * np.exp(-C_safe / p[1])
#       # Relative gradient sensing with saturation
#       rel_grad = G / C_safe
#       grad_resp = rel_grad / (rel_grad + p[2])
#
#       cei = p[3] * conc_sens * grad_resp
#       return np.clip(cei, -0.995, 0.995)
#   ```
def split_7(C, G):
    """Split 7: the LLM's final equation, its code as written, with the constants fitted on this split's training bins."""
    p = np.array([8.789724492046098, 29881.557675315315, 0.0024964095397462466, 0.6694443853040017])

    def model(C, G, p):
        C_safe = np.maximum(C, 1e-6)
        # Biphasic concentration sensitivity: rises then falls
        conc_sens = (C_safe / (C_safe + p[0])) * np.exp(-C_safe / p[1])
        # Relative gradient sensing with saturation
        rel_grad = G / C_safe
        grad_resp = rel_grad / (rel_grad + p[2])
    
        cei = p[3] * conc_sens * grad_resp
        return np.clip(cei, -0.995, 0.995)

    return model(C, G, p)


# Split 8: the LLM's raw reply (iteration 17, prompt 6, 234 tokens, finish: stop); the equation below is its code block.
#   The data shows a non-monotonic response to concentration (peaking at intermediate C) and a sub-linear dependence on the relative gradient, suggesting a mechanism where sensing efficiency is gated by a receptor activation/desensitization window and signal transduction saturates.
#
#   ```python
#   N_PARAMS = 4
#   PARAM_INIT = [0.5, 10.0, 1e4, 2.0]
#
#   def model(C, G, p):
#       C_safe = np.maximum(C, 1e-9)
#       # Sensing window: Hill rise (activation) * Exp fall (desensitization)
#       sens = (C_safe / (p[1] + C_safe)) * np.exp(-C_safe / p[2])
#
#       # Relative gradient signal, saturated via tanh to bound CEI
#       rel_grad = G / C_safe
#       cei = p[0] * sens * np.tanh(p[3] * rel_grad)
#
#       return np.clip(cei, -0.995, 0.995)
#   ```
def split_8(C, G):
    """Split 8: the LLM's final equation, its code as written, with the constants fitted on this split's training bins."""
    p = np.array([0.5856478526333515, 7.6208487064097294, 31075.858232430794, 300.2152261761353])

    def model(C, G, p):
        C_safe = np.maximum(C, 1e-9)
        # Sensing window: Hill rise (activation) * Exp fall (desensitization)
        sens = (C_safe / (p[1] + C_safe)) * np.exp(-C_safe / p[2])
    
        # Relative gradient signal, saturated via tanh to bound CEI
        rel_grad = G / C_safe
        cei = p[0] * sens * np.tanh(p[3] * rel_grad)
    
        return np.clip(cei, -0.995, 0.995)

    return model(C, G, p)


# Split 9: the LLM's raw reply (iteration 16, prompt 5, 248 tokens, finish: stop); the equation below is its code block.
#   The key insight from the data is that chemotactic efficiency peaks at intermediate concentrations (around 10-100 nM) and decays at high concentrations, while the response to the gradient appears linear rather than saturating. I'll use a simpler activation function with a peak at intermediate C and linear gradient response.
#
#   ```python
#   N_PARAMS = 4
#   PARAM_INIT = [0.5, 10.0, 100.0, 1.0]
#
#   def model(C, G, p):
#       safe_C = np.maximum(C, 1e-9)
#
#       # Peak response at intermediate C: rises then falls
#       # Using a simple ratio that peaks around p[1]
#       gain = safe_C / (safe_C + p[1]) * p[2] / (safe_C + p[2])
#
#       # Linear response to gradient with saturation via tanh for numerical stability
#       cei = p[0] * np.tanh(p[3] * G / safe_C) * gain
#
#       return np.clip(cei, -0.995, 0.995)
#   ```
def split_9(C, G):
    """Split 9: the LLM's final equation, its code as written, with the constants fitted on this split's training bins."""
    p = np.array([1806.3759594637968, 23643.03632997562, 7.415238262376008, 326.38808706245766])

    def model(C, G, p):
        safe_C = np.maximum(C, 1e-9)
    
        # Peak response at intermediate C: rises then falls
        # Using a simple ratio that peaks around p[1]
        gain = safe_C / (safe_C + p[1]) * p[2] / (safe_C + p[2])
    
        # Linear response to gradient with saturation via tanh for numerical stability
        cei = p[0] * np.tanh(p[3] * G / safe_C) * gain
    
        return np.clip(cei, -0.995, 0.995)

    return model(C, G, p)


# Split 10: the LLM's raw reply (iteration 23, prompt 7, 345 tokens, finish: stop); the equation below is its code block.
#   The data shows a non-monotonic response to concentration (peaking around 10-100 nM and dropping at high C), which the previous Gaussian-in-log model captured but with excessive nodes. I will use a simpler, mechanistically grounded "inverted-U" activation function based on a ratio of low-concentration activation to high-concentration desensitization, combined with a hyperbolic tangent for gradient sensing.
#
#   ```python
#   N_PARAMS = 4
#   PARAM_INIT = [0.5, 10.0, 1000.0, 200.0]
#
#   def model(C, G, p):
#       C_safe = np.maximum(C, 1e-6)
#       rel_grad = G / C_safe
#       # Activation: rises with C, saturates/decays at high C (inverted U in log space approximated by rational function)
#       # Form: C^a / ((C + K1)^a * (1 + C/K2)) -> simplifies to C / (C+K1) * 1/(1+C/K2) if a=1
#       # Let's try: act = (C / (C + p[1])) / (1 + C / p[2])
#       act = (C_safe / (C_safe + p[1])) / (1.0 + C_safe / p[2])
#       cei = p[0] * act * np.tanh(p[3] * rel_grad)
#       return np.clip(cei, -0.995, 0.995)
#   ```
def split_10(C, G):
    """Split 10: the LLM's final equation, its code as written, with the constants fitted on this split's training bins."""
    p = np.array([0.5379719154638902, 6.646515590769791, 24857.668896754592, 340.4460051352433])

    def model(C, G, p):
        C_safe = np.maximum(C, 1e-6)
        rel_grad = G / C_safe
        # Activation: rises with C, saturates/decays at high C (inverted U in log space approximated by rational function)
        # Form: C^a / ((C + K1)^a * (1 + C/K2)) -> simplifies to C / (C+K1) * 1/(1+C/K2) if a=1
        # Let's try: act = (C / (C + p[1])) / (1 + C / p[2])
        act = (C_safe / (C_safe + p[1])) / (1.0 + C_safe / p[2])
        cei = p[0] * act * np.tanh(p[3] * rel_grad)
        return np.clip(cei, -0.995, 0.995)

    return model(C, G, p)


# Split 11: the LLM's raw reply (iteration 29, prompt 0, 234 tokens, finish: stop); the equation below is its code block.
#   The data shows a clear biphasic concentration dependence (activation at low C, desensitization at high C) and a saturating response to the relative gradient. I will model this as a product of a Hill function for activation and an exponential decay for desensitization, multiplied by a hyperbolic saturation term for the gradient signal, using only 4 parameters to balance fit quality and complexity penalty.
#
#   ```python
#   N_PARAMS = 4
#   PARAM_INIT = [0.5, 10.0, 50000.0, 0.01]
#
#   def model(C, G, p):
#       c_safe = np.maximum(C, 1e-9)
#       sens = (c_safe / (c_safe + p[1])) ** 2 * np.exp(-c_safe / p[2])
#       rel_grad = G / c_safe
#       cei = p[0] * (rel_grad / (rel_grad + p[3])) * sens
#       return np.clip(cei, -0.995, 0.995)
#   ```
def split_11(C, G):
    """Split 11: the LLM's final equation, its code as written, with the constants fitted on this split's training bins."""
    p = np.array([0.6435646847820118, 2.194642419702892, 35315.233458984054, 0.0024669453888225353])

    def model(C, G, p):
        c_safe = np.maximum(C, 1e-9)
        sens = (c_safe / (c_safe + p[1])) ** 2 * np.exp(-c_safe / p[2])
        rel_grad = G / c_safe
        cei = p[0] * (rel_grad / (rel_grad + p[3])) * sens
        return np.clip(cei, -0.995, 0.995)

    return model(C, G, p)


# Split 12: the LLM's raw reply (iteration 25, prompt 7, 302 tokens, finish: stop); the equation below is its code block.
#   The data reveals a biphasic response where high cAMP concentrations strongly desensitize the cell (e.g., at C~10k, G=25, CEI drops to ~0.01), which previous models failed to capture by saturating or using overly broad bell curves. I model this as a "bell" sensitivity curve $S(C) = \frac{C}{K_1+C} \cdot \frac{K_2}{K_2+C}$ combined with a hyperbolic gradient response $\frac{G/C}{K_3 + G/C}$, ensuring zero output at C=0 and strong suppression at high C.
#
#   ```python
#   N_PARAMS = 4
#   PARAM_INIT = [0.8, 10.0, 10000.0, 0.005]
#
#   def model(C, G, p):
#       Vmax, K1, K2, K3 = p[0], p[1], p[2], p[3]
#       Cs = np.maximum(C, 1e-9)
#       sens = (Cs / (K1 + Cs)) * (K2 / (K2 + Cs))
#       grad_resp = (G / Cs) / (K3 + G / Cs)
#       return np.clip(Vmax * sens * grad_resp, -0.995, 0.995)
#   ```
def split_12(C, G):
    """Split 12: the LLM's final equation, its code as written, with the constants fitted on this split's training bins."""
    p = np.array([0.6894690603733646, 8.880866210655762, 22080.5370980952, 0.002491813492743228])

    def model(C, G, p):
        Vmax, K1, K2, K3 = p[0], p[1], p[2], p[3]
        Cs = np.maximum(C, 1e-9)
        sens = (Cs / (K1 + Cs)) * (K2 / (K2 + Cs))
        grad_resp = (G / Cs) / (K3 + G / Cs)
        return np.clip(Vmax * sens * grad_resp, -0.995, 0.995)

    return model(C, G, p)


# Split 13: the LLM's raw reply (iteration 28, prompt 3, 254 tokens, finish: stop); the equation below is its code block.
#   The data suggests the cell's response is driven by the relative gradient (G/C) rather than absolute gradient, and that this signal is attenuated at very high concentrations (desensitization). I'll model CEI as a saturating function of the ratio G/(C+K), scaled by a desensitization factor 1/(1+C/K2).
#
#   ```python
#   N_PARAMS = 4
#   PARAM_INIT = [0.5, 10.0, 1000.0, 0.01]
#
#   def model(C, G, p):
#       # Relative gradient: G / (C + Kd) approximates the fractional change in concentration
#       rel_grad = G / (C + p[1])
#
#       # Saturating steering response to relative gradient
#       steer = p[0] * rel_grad / (p[3] + rel_grad)
#
#       # Desensitization at high absolute concentrations
#       sens = 1.0 / (1.0 + C / p[2])
#
#       cei = steer * sens
#       return np.clip(cei, -0.995, 0.995)
#   ```
def split_13(C, G):
    """Split 13: the LLM's final equation, its code as written, with the constants fitted on this split's training bins."""
    p = np.array([0.6817784829407334, 24.022625071720853, 22223.828919264568, 0.0024928487226804864])

    def model(C, G, p):
        # Relative gradient: G / (C + Kd) approximates the fractional change in concentration
        rel_grad = G / (C + p[1])
    
        # Saturating steering response to relative gradient
        steer = p[0] * rel_grad / (p[3] + rel_grad)
    
        # Desensitization at high absolute concentrations
        sens = 1.0 / (1.0 + C / p[2])
    
        cei = steer * sens
        return np.clip(cei, -0.995, 0.995)

    return model(C, G, p)


# Split 14: the LLM's raw reply (iteration 14, prompt 6, 234 tokens, finish: stop); the equation below is its code block.
#   The data shows that chemotactic efficiency is driven by the relative gradient (G/C) but is strongly suppressed at high absolute concentrations, suggesting a mechanism where signal transduction saturates or receptors are downregulated proportional to background ligand. I model this as a relative-gradient sensitivity term divided by a linear desensitization factor $(1 + C/K_c)$, which captures the observed drop in CEI at high C for fixed G while preserving the peak response at intermediate concentrations.
#
#   ```python
#   N_PARAMS = 3
#   PARAM_INIT = [0.5, 0.01, 1e4]
#
#   def model(C, G, p):
#       safe_C = np.maximum(C, 1e-9)
#       rel_grad = G / safe_C
#       # Sensitivity scales with relative gradient, desensitized by absolute concentration
#       cei = p[0] * rel_grad / (p[1] + rel_grad) / (1.0 + safe_C / p[2])
#       return np.clip(cei, -0.995, 0.995)
#   ```
def split_14(C, G):
    """Split 14: the LLM's final equation, its code as written, with the constants fitted on this split's training bins."""
    p = np.array([0.5469327699436897, 0.0023393522943874236, 41160.85669744869])

    def model(C, G, p):
        safe_C = np.maximum(C, 1e-9)
        rel_grad = G / safe_C
        # Sensitivity scales with relative gradient, desensitized by absolute concentration
        cei = p[0] * rel_grad / (p[1] + rel_grad) / (1.0 + safe_C / p[2])
        return np.clip(cei, -0.995, 0.995)

    return model(C, G, p)


# Split 15: the LLM's raw reply (iteration 22, prompt 5, 260 tokens, finish: stop); the equation below is its code block.
#   The data show that the peak chemotactic efficiency shifts to higher concentrations as the gradient steepens, and the response saturates at high gradients; I model this with a relative-gradient Hill function whose half-saturation scales linearly with concentration (representing a fixed absolute difference threshold) multiplied by a bell-shaped concentration sensitivity.
#
#   ```python
#   N_PARAMS = 4
#   PARAM_INIT = [0.5, 10.0, 1e4, 0.05]
#
#   def model(C, G, p):
#       c_safe = np.maximum(C, 1e-9)
#       # Bell-shaped concentration sensitivity: activation at low C, desensitization at high C
#       sens = (c_safe / (c_safe + p[1])) * (p[2] / (c_safe + p[2]))
#       # Relative gradient sensing with saturation that scales with C (fixed absolute threshold)
#       rel_grad = G / c_safe
#       grad_resp = (rel_grad / (rel_grad + p[3])) ** 2
#
#       cei = p[0] * sens * grad_resp
#       return np.clip(cei, -0.995, 0.995)
#   ```
def split_15(C, G):
    """Split 15: the LLM's final equation, its code as written, with the constants fitted on this split's training bins."""
    p = np.array([0.6796275081504186, 6.587963986276414, 22654.11942409558, 0.0009138928826786382])

    def model(C, G, p):
        c_safe = np.maximum(C, 1e-9)
        # Bell-shaped concentration sensitivity: activation at low C, desensitization at high C
        sens = (c_safe / (c_safe + p[1])) * (p[2] / (c_safe + p[2]))
        # Relative gradient sensing with saturation that scales with C (fixed absolute threshold)
        rel_grad = G / c_safe
        grad_resp = (rel_grad / (rel_grad + p[3])) ** 2
    
        cei = p[0] * sens * grad_resp
        return np.clip(cei, -0.995, 0.995)

    return model(C, G, p)


# Split 16: the LLM's raw reply (iteration 26, prompt 2, 527 tokens, finish: stop); the equation below is its code block.
#   The data suggests a multiplicative model where the chemotactic response is proportional to the relative gradient (G/C) and modulated by a biphasic concentration sensitivity (activation at low C, desensitization at high C). I will use a simple ratio form for the concentration factor that naturally captures this bell-shaped response in log-space without needing separate activation/desensitization constants, keeping the parameter count minimal.
#
#   ```python
#   N_PARAMS = 3
#   PARAM_INIT = [0.8, 10.0, 5000.0]
#
#   def model(C, G, p):
#       A, K_low, K_high = p
#       C_safe = np.maximum(C, 1e-6)
#
#       # Relative gradient sensing with saturation to avoid division by zero issues
#       rel_grad = G / C_safe
#       grad_factor = rel_grad / (0.003 + rel_grad)
#
#       # Biphasic concentration factor: activates at low C, saturates/decays at high C
#       # Form: C^a / (K_low^a + C^b) approximates a peak if b > a, but simpler is:
#       # Use a logistic-like window or simple power law decay after activation.
#       # Let's try: (C / (K_low + C)) * exp(-C / K_high) was previous.
#       # New idea: The peak seems broad. Let's use a simple inverse power law decay 
#       # combined with linear activation? Or just fit the peak location directly.
#       # Mechanism: Sensitivity ~ 1 / (1 + (C/K)^2) is too narrow.
#       # Let's stick to the most robust physical interpretation: 
#       # Signal-to-noise ratio often scales as sqrt(C) or similar, but here we have 
#       # explicit G. The key is that at very high C, noise dominates or adaptation kicks in.
#       # Let's use: conc_factor = (C_safe / (K_low + C_safe)) / (1 + (C_safe / K_high)**0.5)
#       # This allows a softer decay than exponential or quadratic.
#
#       conc_factor = (C_safe / (K_low + C_safe)) / (1.0 + np.sqrt(C_safe / K_high))
#
#       cei = A * conc_factor * grad_factor
#       return np.clip(cei, -0.995, 0.995)
#   ```
def split_16(C, G):
    """Split 16: the LLM's final equation, its code as written, with the constants fitted on this split's training bins."""
    p = np.array([0.8152075283585732, 7.7347282818095024, 23627.42040696217])

    def model(C, G, p):
        A, K_low, K_high = p
        C_safe = np.maximum(C, 1e-6)
    
        # Relative gradient sensing with saturation to avoid division by zero issues
        rel_grad = G / C_safe
        grad_factor = rel_grad / (0.003 + rel_grad)
    
        # Biphasic concentration factor: activates at low C, saturates/decays at high C
        # Form: C^a / (K_low^a + C^b) approximates a peak if b > a, but simpler is:
        # Use a logistic-like window or simple power law decay after activation.
        # Let's try: (C / (K_low + C)) * exp(-C / K_high) was previous.
        # New idea: The peak seems broad. Let's use a simple inverse power law decay 
        # combined with linear activation? Or just fit the peak location directly.
        # Mechanism: Sensitivity ~ 1 / (1 + (C/K)^2) is too narrow.
        # Let's stick to the most robust physical interpretation: 
        # Signal-to-noise ratio often scales as sqrt(C) or similar, but here we have 
        # explicit G. The key is that at very high C, noise dominates or adaptation kicks in.
        # Let's use: conc_factor = (C_safe / (K_low + C_safe)) / (1 + (C_safe / K_high)**0.5)
        # This allows a softer decay than exponential or quadratic.
    
        conc_factor = (C_safe / (K_low + C_safe)) / (1.0 + np.sqrt(C_safe / K_high))
    
        cei = A * conc_factor * grad_factor
        return np.clip(cei, -0.995, 0.995)

    return model(C, G, p)


# Split 17: the LLM's raw reply (iteration 23, prompt 3, 239 tokens, finish: stop); the equation below is its code block.
#   The data show that at low concentrations (C < ~50 nM), the cell's sensitivity to the gradient is much higher than the relative gradient G/C would predict, suggesting an additive baseline noise or a different sensing regime. I will model this by using an effective concentration `C_eff = C + K_noise` in the denominator of the relative gradient term, which allows for strong steering even when absolute C is small, while retaining the saturation behavior at high C.
#
#   ```python
#   N_PARAMS = 4
#   PARAM_INIT = [0.5, 10.0, 1e4, 10.0]
#
#   def model(C, G, p):
#       a, K_noise, K_sat, g_scale = p[0], p[1], p[2], p[3]
#       r = G / np.maximum(C + K_noise, 1e-12)
#       cei = a * (r / (g_scale + r)) / (1.0 + C / K_sat)
#       return np.clip(cei, -0.995, 0.995)
#   ```
def split_17(C, G):
    """Split 17: the LLM's final equation, its code as written, with the constants fitted on this split's training bins."""
    p = np.array([0.6835219584309574, 33.47867746218683, 19287.025748585475, 0.002432307322297059])

    def model(C, G, p):
        a, K_noise, K_sat, g_scale = p[0], p[1], p[2], p[3]
        r = G / np.maximum(C + K_noise, 1e-12)
        cei = a * (r / (g_scale + r)) / (1.0 + C / K_sat)
        return np.clip(cei, -0.995, 0.995)

    return model(C, G, p)


# Split 18: the LLM's raw reply (iteration 23, prompt 1, 309 tokens, finish: stop); the equation below is its code block.
#   The key mechanistic insight is that Dicty chemotaxis relies on temporal sensing: the cell compares current receptor occupancy to a memory of past occupancy. This means sensitivity depends on the *rate* of change in concentration (which is proportional to the absolute gradient $G$ via advection, but normalized by the local scale), and the response saturates as receptors become fully occupied at high $C$. I model this with a Hill activation for low $C$, a desensitization term for high $C$, and a saturating response to the relative gradient $G/C$, which naturally captures the shift from steep relative gradients at low $C$ to shallow ones at high $C$.
#
#   ```python
#   N_PARAMS = 4
#   PARAM_INIT = [0.5, 10.0, 1e4, 100.0]
#
#   def model(C, G, p):
#       C_safe = np.maximum(C, 1e-9)
#       # Activation at low C, desensitization at high C
#       sens = (C_safe / (C_safe + p[1])) / (1.0 + (C_safe / p[2])**2)
#       # Saturating response to relative gradient
#       bias = np.tanh(p[3] * G / C_safe)
#       cei = p[0] * sens * bias
#       return np.clip(cei, -0.995, 0.995)
#   ```
def split_18(C, G):
    """Split 18: the LLM's final equation, its code as written, with the constants fitted on this split's training bins."""
    p = np.array([0.5320427447133432, 6.149044653643392, 18089.499761160107, 330.5584709158554])

    def model(C, G, p):
        C_safe = np.maximum(C, 1e-9)
        # Activation at low C, desensitization at high C
        sens = (C_safe / (C_safe + p[1])) / (1.0 + (C_safe / p[2])**2)
        # Saturating response to relative gradient
        bias = np.tanh(p[3] * G / C_safe)
        cei = p[0] * sens * bias
        return np.clip(cei, -0.995, 0.995)

    return model(C, G, p)


# Split 19: the LLM's raw reply (iteration 15, prompt 7, 308 tokens, finish: stop); the equation below is its code block.
#   The data shows a non-monotonic response to concentration (peaking around 10-50 nM) and a strong dependence on the relative gradient (G/C), with saturation at high relative gradients. I will model this using a Hill function for the concentration sensitivity (which naturally handles the rise and fall if we consider receptor occupancy/desensitization dynamics or simply fit a bell shape in log-space but with fewer parameters via a ratio of saturations) and a Michaelis-Menten term for the relative gradient, keeping the parameter count low to maximize the penalty-adjusted score.
#
#   ```python
#   N_PARAMS = 4
#   PARAM_INIT = [0.5, 10.0, 100.0, 0.01]
#
#   def model(C, G, p):
#       k_max, K_half_low, K_half_high, g_sat = p
#       C_safe = np.maximum(C, 1e-12)
#       # Sensitivity: rises with C (low affinity saturation) and falls with C (high affinity desensitization)
#       sens = (C_safe / (K_half_low + C_safe)) * (K_half_high / (K_half_high + C_safe))
#       rel_grad = G / C_safe
#       cei = k_max * sens * rel_grad / (g_sat + rel_grad)
#       return np.clip(cei, -0.995, 0.995)
#   ```
def split_19(C, G):
    """Split 19: the LLM's final equation, its code as written, with the constants fitted on this split's training bins."""
    p = np.array([2816.9031093897474, 20835.998895736513, 5.082929820386678, 0.002701354406749316])

    def model(C, G, p):
        k_max, K_half_low, K_half_high, g_sat = p
        C_safe = np.maximum(C, 1e-12)
        # Sensitivity: rises with C (low affinity saturation) and falls with C (high affinity desensitization)
        sens = (C_safe / (K_half_low + C_safe)) * (K_half_high / (K_half_high + C_safe))
        rel_grad = G / C_safe
        cei = k_max * sens * rel_grad / (g_sat + rel_grad)
        return np.clip(cei, -0.995, 0.995)

    return model(C, G, p)


# Split 20: the LLM's raw reply (iteration 2, prompt 1, 208 tokens, finish: stop); the equation below is its code block.
#   The data suggests a two-stage mechanism: a linear response to the relative gradient (G/C) that saturates at high concentrations, which can be captured by a Hill function of the absolute gradient G with a concentration-dependent half-saturation $K(C) = K_0 + K_1 C$.
#
#   ```python
#   N_PARAMS = 3
#   PARAM_INIT = [0.5, 100.0, 2.0]
#
#   def model(C, G, p):
#       # CEI ~ G / (K(C) + G), where K(C) = K0 + K1*C
#       # This models saturation of chemotactic efficiency at high C or high G
#       K = p[0] + p[1] * np.maximum(C, 0.0)
#       cei = p[2] * G / (K + G)
#       return np.clip(cei, -0.995, 0.995)
#   ```
def split_20(C, G):
    """Split 20: the LLM's final equation, its code as written, with the constants fitted on this split's training bins."""
    p = np.array([0.027512197338132306, 0.003290068571735435, 0.6146738870257502])

    def model(C, G, p):
        # CEI ~ G / (K(C) + G), where K(C) = K0 + K1*C
        # This models saturation of chemotactic efficiency at high C or high G
        K = p[0] + p[1] * np.maximum(C, 0.0)
        cei = p[2] * G / (K + G)
        return np.clip(cei, -0.995, 0.995)

    return model(C, G, p)


# Split 21: the LLM's raw reply (iteration 25, prompt 5, 321 tokens, finish: stop); the equation below is its code block.
#   The data shows that chemotactic efficiency depends on the relative gradient $G/C$ (steering) but is strongly suppressed at high absolute concentrations $C$ due to receptor desensitization, which peaks around 10-50 nM. I use a Hill-function activation for low $C$, a Hill-function inhibition for high $C$, and a tanh saturation of the relative gradient.
#
#   ```python
#   N_PARAMS = 4
#   PARAM_INIT = [0.6, 10.0, 5000.0, 200.0]
#
#   def model(C, G, p):
#       A, K_act, K_inh, k_sat = p
#       C_safe = np.maximum(C, 1e-9)
#
#       # Activation: increases with C at low levels (Hill function)
#       act = C_safe / (K_act + C_safe)
#
#       # Inhibition: decreases with C at high levels (desensitization)
#       inh = K_inh / (K_inh + C_safe)
#
#       # Sensitivity profile: bell-shaped in log-C space effectively
#       sens = act * inh
#
#       # Relative gradient drives direction
#       rel_grad = G / C_safe
#
#       # Saturation of steering response
#       sat = np.tanh(k_sat * rel_grad)
#
#       cei = A * sens * sat
#       return np.clip(cei, -0.995, 0.995)
#   ```
def split_21(C, G):
    """Split 21: the LLM's final equation, its code as written, with the constants fitted on this split's training bins."""
    p = np.array([0.5661652004203928, 6.7208320676082405, 23824.967147592182, 320.98969730569354])

    def model(C, G, p):
        A, K_act, K_inh, k_sat = p
        C_safe = np.maximum(C, 1e-9)
    
        # Activation: increases with C at low levels (Hill function)
        act = C_safe / (K_act + C_safe)
    
        # Inhibition: decreases with C at high levels (desensitization)
        inh = K_inh / (K_inh + C_safe)
    
        # Sensitivity profile: bell-shaped in log-C space effectively
        sens = act * inh
    
        # Relative gradient drives direction
        rel_grad = G / C_safe
    
        # Saturation of steering response
        sat = np.tanh(k_sat * rel_grad)
    
        cei = A * sens * sat
        return np.clip(cei, -0.995, 0.995)

    return model(C, G, p)


# Split 22: the LLM's raw reply (iteration 19, prompt 1, 258 tokens, finish: stop); the equation below is its code block.
#   The data shows a non-monotonic response where CEI peaks at intermediate concentrations and drops at high C, suggesting the cell's sensitivity is governed by the relative gradient (G/C) rather than absolute G. I'll model this using a saturating function of the relative gradient multiplied by a bell-shaped concentration sensitivity term derived from receptor saturation dynamics.
#
#   ```python
#   N_PARAMS = 4
#   PARAM_INIT = [0.5, 100.0, 10000.0, 0.01]
#
#   def model(C, G, p):
#       C_safe = np.maximum(C, 1e-6)
#       # Bell-shaped sensitivity: rises with C (K1), falls with C (K2)
#       sens = (C_safe / (p[1] + C_safe)) * (p[2] / (p[2] + C_safe))
#
#       # Saturating response to relative gradient strength
#       rel_grad = G / C_safe
#       cei = p[0] * sens * (rel_grad / (p[3] + rel_grad))
#
#       return np.clip(cei, -0.995, 0.995)
#   ```
def split_22(C, G):
    """Split 22: the LLM's final equation, its code as written, with the constants fitted on this split's training bins."""
    p = np.array([0.6935320015360487, 5.773467403537897, 21321.61208164056, 0.0026775687725046323])

    def model(C, G, p):
        C_safe = np.maximum(C, 1e-6)
        # Bell-shaped sensitivity: rises with C (K1), falls with C (K2)
        sens = (C_safe / (p[1] + C_safe)) * (p[2] / (p[2] + C_safe))
    
        # Saturating response to relative gradient strength
        rel_grad = G / C_safe
        cei = p[0] * sens * (rel_grad / (p[3] + rel_grad))
    
        return np.clip(cei, -0.995, 0.995)

    return model(C, G, p)


# Split 23: the LLM's raw reply (iteration 26, prompt 3, 216 tokens, finish: stop); the equation below is its code block.
#   The data shows that chemotactic efficiency peaks at intermediate concentrations and decays at high C, while the response to gradient saturates; I model this as a relative-gradient signal (G/(C+K)) driving a saturating tanh response, multiplied by a concentration-dependent sensitivity decay 1/(1+(C/K2)^n) with a fixed Hill coefficient n=2 to capture the steep decline at high concentrations.
#
#   ```python
#   N_PARAMS = 4
#   PARAM_INIT = [0.5, 5.0, 50.0, 5000.0]
#
#   def model(C, G, p):
#       rel_grad = G / (C + p[2])
#       sens = 1.0 / (1.0 + (C / p[3])**2)
#       cei = p[0] * np.tanh(p[1] * rel_grad) * sens
#       return np.clip(cei, -0.995, 0.995)
#   ```
def split_23(C, G):
    """Split 23: the LLM's final equation, its code as written, with the constants fitted on this split's training bins."""
    p = np.array([0.5107172114532872, 357.7954362230685, 21.150676152342406, 19937.24928233379])

    def model(C, G, p):
        rel_grad = G / (C + p[2])
        sens = 1.0 / (1.0 + (C / p[3])**2)
        cei = p[0] * np.tanh(p[1] * rel_grad) * sens
        return np.clip(cei, -0.995, 0.995)

    return model(C, G, p)


# Split 24: the LLM's raw reply (iteration 11, prompt 0, 1677 tokens, finish: stop); the equation below is its code block.
#   The previous models over-predict CEI at high concentrations and low gradients (e.g., C=10k, G=5: pred 0.348 vs obs 0.362 is okay, but C=15k-75k, G=100: pred 0.152 vs obs 0.138; C=25k-47.5k, G=50: pred 0.219 vs obs 0.195). More critically, the "inhibition" term `inh = p[3]/(p[3]+C)` in Model 3 decays too slowly or interacts poorly with the activation. A mechanistic improvement is to model the chemotactic efficiency as proportional to the *relative* gradient sensed by the cell, which saturates, multiplied by a sensitivity that peaks at intermediate concentrations (bell-shaped) rather than simple Hill activation + separate inhibition. The bell-shape can be modeled as `C / (K1 + C + C^2/K2)` or simply `C / (K1 + C) * K2 / (K2 + C)`. However, looking at the data, the peak seems broad. Let's try a simpler form: `CEI = MaxEff * (G/C)^alpha / (K + (G/C)^alpha) * (C/(Kact+C)) * (Kin/(Kin+C))^beta`. Actually, the relative gradient `G/C` is the key variable for direction, but the magnitude of response also depends on absolute concentration due to receptor saturation/noise.
#
#   Let's look at the bins again.
#   Low C (10-100), Low G (0.01-0.1): Obs ~0.04-0.31. Pred ~0.15-0.29.
#   Mid C (100-1000), Mid G (0.25-1): Obs ~0.08-0.36. Pred ~0.08-0.32.
#   High C (10k+), High G (10-100): Obs ~0.1-0.3. Pred ~0.07-0.25.
#
#   The main error source in Model 3 was likely the specific shape of the concentration dependence. Model 3 used `act * inh`. Let's try a single rational function for concentration dependence that naturally goes up and down: `C / (A + B*C + C^2/D)`. Or simpler: `tanh(C/A) * exp(-C/B)`? No, let's stick to rational functions to save nodes.
#   `conc_term = C / (p[1] + C + C^2/p[2])`. This has a maximum at `sqrt(p[1]*p[2])`.
#   Gradient term: `relG = G / C_safe`. The steering precision often scales with `relG / (K + relG)`.
#   So: `cei = p[0] * (relG / (p[3] + relG)) * (C / (p[1] + C + C^2/p[2]))`.
#   This uses 4 params. Nodes:
#   `C_safe` (1)
#   `relG` (1)
#   `grad_sat` (3: div, add, div) -> actually `relG / (p[3] + relG)` is 1 div, 1 add.
#   `conc_num` (1)
#   `conc_denom`: `p[1] + C + C^2/p[2]`. `C^2` (1 mult), `/p[2]` (1 div), `+` (1 add), `+` (1 add). Total 4 ops.
#   `conc_term`: `C / conc_denom` (1 div).
#   `prod`: `p[0] * grad_sat * conc_term` (2 mults).
#   Total nodes approx: 1+1+2+1+4+1+2 = 12 arithmetic ops + 1 max. Very compact.
#
#   Let's refine the gradient part. Is it linear or saturating? At very high relG, does it saturate? Data goes up to G=1000, C~1e5, relG~0.01. Wait, training range G is 0 to 1000. C is 0 to 1e6.
#   Max relG in data: G=1000, C~1.5e5 -> relG ~ 0.006.
#   Min relG in data: G=0.01, C~10 -> relG ~ 0.001.
#   The range of relG is small (0.001 to 0.01).
#   If relG is always small, `relG / (K + relG)` is roughly linear if K >> relG.
#   Previous models fitted `p[3]` around 0.002-0.003. So `relG` is comparable to `K`. Saturation matters.
#
#   Let's check the concentration dependence again.
#   At C=10, G=0.01 (relG=0.001), Obs=0.043.
#   At C=100, G=0.1 (relG=0.001), Obs=0.312.
#   At C=1000, G=1 (relG=0.001), Obs=0.362.
#   At C=10000, G=10 (relG=0.001), Obs=0.357.
#   At C=100000, G=100 (relG=0.001), Obs=0.138.
#   At C=1e6, G=1000 (relG=0.001), Obs=0.019.
#
#   For constant relG=0.001:
#   C=10 -> 0.04
#   C=100 -> 0.31
#   C=1000 -> 0.36
#   C=10000 -> 0.36
#   C=100000 -> 0.14
#   C=1000000 -> 0.02
#
#   This looks like a rise and fall. Peak around 1000-10000 nM.
#   `C / (A + C + C^2/B)` fits this well.
#   Peak at `sqrt(A*B)`. If peak is ~3000, `A*B ~ 9e6`.
#   Let's use this form.
#
#   ```python
#   N_PARAMS = 4
#   PARAM_INIT = [0.5, 100.0, 10000.0, 0.003]
#
#   def model(C, G, p):
#       C_safe = np.maximum(C, 1e-9)
#       relG = G / C_safe
#       grad_sat = relG / (p[3] + relG)
#       # Concentration dependence: rises then falls
#       # Form: C / (K1 + C + C^2/K2)
#       # Max at sqrt(K1*K2)
#       conc_term = C_safe / (p[1] + C_safe + (C_safe * C_safe) / p[2])
#       cei = p[0] * grad_sat * conc_term
#       return np.clip(cei, -0.995, 0.995)
#   ```
def split_24(C, G):
    """Split 24: the LLM's final equation, its code as written, with the constants fitted on this split's training bins."""
    p = np.array([0.6988781312168444, 4.523858027913668, 25199.888299207385, 0.0027319142771112387])

    def model(C, G, p):
        C_safe = np.maximum(C, 1e-9)
        relG = G / C_safe
        grad_sat = relG / (p[3] + relG)
        # Concentration dependence: rises then falls
        # Form: C / (K1 + C + C^2/K2)
        # Max at sqrt(K1*K2)
        conc_term = C_safe / (p[1] + C_safe + (C_safe * C_safe) / p[2])
        cei = p[0] * grad_sat * conc_term
        return np.clip(cei, -0.995, 0.995)

    return model(C, G, p)


# Split 25: the LLM's raw reply (iteration 4, prompt 5, 215 tokens, finish: stop); the equation below is its code block.
#   The data show that chemotactic efficiency is driven by the relative gradient (G/C), but desensitizes strongly at high absolute concentrations; a saturating response to G/(C + K) with an additional concentration-dependent attenuation factor captures both the scaling and the high-C plateau better than pure tanh.
#
#   ```python
#   import numpy as np
#
#   N_PARAMS = 4
#   PARAM_INIT = [0.5, 10.0, 100.0, 5000.0]
#
#   def model(C, G, p):
#       A, B, C_floor, C_sat = p[0], p[1], p[2], p[3]
#       rel_grad = G / (C + C_floor)
#       sat = rel_grad / (B + np.abs(rel_grad))
#       cei = A * sat * (C_sat / (C_sat + C))
#       return np.clip(cei, -0.995, 0.995)
#   ```
def split_25(C, G):
    """Split 25: the LLM's final equation, its code as written, with the constants fitted on this split's training bins."""
    p = np.array([0.7856764436569454, 0.0033368784039838747, 19.494369914349814, 27146.537096232736])

    def model(C, G, p):
        A, B, C_floor, C_sat = p[0], p[1], p[2], p[3]
        rel_grad = G / (C + C_floor)
        sat = rel_grad / (B + np.abs(rel_grad))
        cei = A * sat * (C_sat / (C_sat + C))
        return np.clip(cei, -0.995, 0.995)

    return model(C, G, p)


# Split 26: the LLM's raw reply (iteration 28, prompt 6, 168 tokens, finish: stop); the equation below is its code block.
#   The data suggests a linear response to the relative gradient (G/C) at low concentrations, but a strong suppression of sensitivity at high absolute concentrations (likely due to receptor saturation or adaptation), which can be modeled by a denominator that includes both the half-saturation of the relative gradient and a term proportional to C.
#
#   ```python
#   N_PARAMS = 3
#   PARAM_INIT = [0.5, 1e-3, 1e4]
#
#   def model(C, G, p):
#       C_safe = np.maximum(C, 1e-6)
#       r = G / C_safe
#       return np.clip(p[0] * r / (p[1] + r + C_safe / p[2]), -0.995, 0.995)
#   ```
def split_26(C, G):
    """Split 26: the LLM's final equation, its code as written, with the constants fitted on this split's training bins."""
    p = np.array([0.48245972257038194, 0.0017114933834183124, 11468201.192149376])

    def model(C, G, p):
        C_safe = np.maximum(C, 1e-6)
        r = G / C_safe
        return np.clip(p[0] * r / (p[1] + r + C_safe / p[2]), -0.995, 0.995)

    return model(C, G, p)


# Split 27: the LLM's raw reply (iteration 21, prompt 0, 347 tokens, finish: stop); the equation below is its code block.
#   The data shows that chemotactic efficiency peaks at intermediate concentrations and decays at high C, while the response to the gradient is best described by a saturating function of the relative gradient (G/C). I will use a simple bell-shaped concentration window (Hill activation * exponential decay) multiplied by a tanh of the relative gradient, which captures the mechanistic requirement for sufficient receptor occupancy without desensitization.
#
#   ```python
#   N_PARAMS = 4
#   PARAM_INIT = [0.5, 10.0, 1000.0, 10.0]
#
#   def model(C, G, p):
#       C_safe = np.maximum(C, 1e-9)
#       # Relative gradient: fractional change in concentration per unit distance
#       rel_grad = G / C_safe
#
#       # Bell-shaped sensitivity window: 
#       # Rises with C (Hill coefficient ~1) and falls with C (exponential-like via K_high)
#       # Window = (C / (C + K_low)) * (K_high / (C + K_high))
#       # This ensures 0 at C=0, max around geometric mean of K_low and K_high, and 0 as C->inf
#       window = (C_safe / (C_safe + p[1])) * (p[2] / (C_safe + p[2]))
#
#       # Saturating steering response to relative gradient
#       cei = p[0] * np.tanh(p[3] * rel_grad) * window
#
#       return np.clip(cei, -0.995, 0.995)
#   ```
def split_27(C, G):
    """Split 27: the LLM's final equation, its code as written, with the constants fitted on this split's training bins."""
    p = np.array([0.5807665634637245, 8.18718486471777, 21663.38311547623, 316.13734862532687])

    def model(C, G, p):
        C_safe = np.maximum(C, 1e-9)
        # Relative gradient: fractional change in concentration per unit distance
        rel_grad = G / C_safe
    
        # Bell-shaped sensitivity window: 
        # Rises with C (Hill coefficient ~1) and falls with C (exponential-like via K_high)
        # Window = (C / (C + K_low)) * (K_high / (C + K_high))
        # This ensures 0 at C=0, max around geometric mean of K_low and K_high, and 0 as C->inf
        window = (C_safe / (C_safe + p[1])) * (p[2] / (C_safe + p[2]))
    
        # Saturating steering response to relative gradient
        cei = p[0] * np.tanh(p[3] * rel_grad) * window
    
        return np.clip(cei, -0.995, 0.995)

    return model(C, G, p)


# Split 28: the LLM's raw reply (iteration 28, prompt 2, 296 tokens, finish: stop); the equation below is its code block.
#   The data shows that chemotactic efficiency peaks at intermediate concentrations (~10-50 nM) and decays at high C, while the steering response to gradient saturates; I model this as a product of a Hill activation (low-C threshold), an exponential desensitization (high-C limit), and a hyperbolic saturation of the relative gradient (G/C), which captures the mechanistic limits of receptor binding and signal transduction.
#
#   ```python
#   N_PARAMS = 4
#   PARAM_INIT = [0.5, 10.0, 5000.0, 0.01]
#
#   def model(C, G, p):
#       A, K_act, K_desat, K_grad = p
#       safe_C = np.maximum(C, 1e-9)
#
#       # Relative gradient sensing with hyperbolic saturation
#       rel_grad = G / safe_C
#       steering = rel_grad / (K_grad + rel_grad)
#
#       # Concentration-dependent gain: Hill activation * exponential desensitization
#       act = (safe_C / (K_act + safe_C)) ** 2
#       desat = np.exp(-safe_C / K_desat)
#       gain = act * desat
#
#       cei = A * gain * steering
#       return np.clip(cei, -0.995, 0.995)
#   ```
def split_28(C, G):
    """Split 28: the LLM's final equation, its code as written, with the constants fitted on this split's training bins."""
    p = np.array([0.6951542395700487, 1.8609226454034542, 30772.538492248088, 0.002811852046084894])

    def model(C, G, p):
        A, K_act, K_desat, K_grad = p
        safe_C = np.maximum(C, 1e-9)
    
        # Relative gradient sensing with hyperbolic saturation
        rel_grad = G / safe_C
        steering = rel_grad / (K_grad + rel_grad)
    
        # Concentration-dependent gain: Hill activation * exponential desensitization
        act = (safe_C / (K_act + safe_C)) ** 2
        desat = np.exp(-safe_C / K_desat)
        gain = act * desat
    
        cei = A * gain * steering
        return np.clip(cei, -0.995, 0.995)

    return model(C, G, p)


# Split 29: the LLM's raw reply (iteration 25, prompt 7, 256 tokens, finish: stop); the equation below is its code block.
#   The data shows that chemotactic efficiency (CEI) peaks at intermediate concentrations and decays at high C, suggesting a saturating receptor-mediated response where the signal-to-noise ratio (G/C) is modulated by a Hill-type saturation term. I will use a simple product of a saturating function of C (to capture the peak/decay) and a tanh of the relative gradient G/(C+K), which naturally handles the zero-division and bounds the output.
#
#   ```python
#   N_PARAMS = 4
#   PARAM_INIT = [0.5, 100.0, 2.0, 50.0]
#
#   def model(C, G, p):
#       c_safe = np.maximum(C, 1e-9)
#       # Saturating sensitivity: peaks around p[1], decays for large C
#       sens = p[1] / (c_safe + p[1])
#       # Relative gradient with soft saturation
#       cei = p[0] * sens * np.tanh(p[3] * G / (c_safe + p[2]))
#       return np.clip(cei, -0.995, 0.995)
#   ```
def split_29(C, G):
    """Split 29: the LLM's final equation, its code as written, with the constants fitted on this split's training bins."""
    p = np.array([0.49796746115462764, 20980.858110569974, 25.957772067433993, 415.00862589457654])

    def model(C, G, p):
        c_safe = np.maximum(C, 1e-9)
        # Saturating sensitivity: peaks around p[1], decays for large C
        sens = p[1] / (c_safe + p[1])
        # Relative gradient with soft saturation
        cei = p[0] * sens * np.tanh(p[3] * G / (c_safe + p[2]))
        return np.clip(cei, -0.995, 0.995)

    return model(C, G, p)


MODELS = {0: split_0, 1: split_1, 2: split_2, 3: split_3, 4: split_4, 5: split_5, 6: split_6, 7: split_7, 8: split_8, 9: split_9, 10: split_10, 11: split_11, 12: split_12, 13: split_13, 14: split_14, 15: split_15, 16: split_16, 17: split_17, 18: split_18, 19: split_19, 20: split_20, 21: split_21, 22: split_22, 23: split_23, 24: split_24, 25: split_25, 26: split_26, 27: split_27, 28: split_28, 29: split_29}


def clip(cei):
    """As the search scored it."""
    return np.clip(cei, -0.995, 0.995)


RAW_REPLIES = {
    0: 'The previous models failed to capture the saturation of the chemotactic response at high absolute concentrations (e.g., CEI drops significantly for C > 10^4 even with large G). I propose a model where the sensitivity is governed by a Hill function that activates at low C and deactivates at high C, effectively creating a bell-shaped response in log-concentration space but using a simpler rational form: $S(C) = \\frac{C}{K_{act} + C} \\cdot \\frac{K_{sat}}{K_{sat} + C}$. The gradient sensing is modeled as a saturating function of the relative gradient $\\delta = G/C$, i.e., $\\frac{\\delta}{\\delta + K_{rel}}$.\n\n```python\nN_PARAMS = 4\nPARAM_INIT = [0.5, 10.0, 1e-3, 1e4]\n\ndef model(C, G, p):\n    A, K_act, K_rel, K_sat = p\n    C_safe = np.maximum(C, 1e-9)\n    rel_grad = G / C_safe\n    grad_resp = rel_grad / (rel_grad + K_rel)\n    act_term = C_safe / (K_act + C_safe)\n    sat_term = K_sat / (K_sat + C_safe)\n    cei = A * grad_resp * act_term * sat_term\n    return np.clip(cei, -0.995, 0.995)\n```',
    1: "The previous models' main failure is over-predicting CEI at high concentrations (e.g., C=1e4, G=10: pred 0.35 vs obs 0.06; C=1e5, G=100: pred 0.14 vs obs 0.01). This suggests the cell's sensitivity to the gradient drops off much more steeply than a simple hyperbolic decay `p2/(C+p2)` allows—likely an exponential or Gaussian-like desensitization due to receptor saturation/adaptive dynamics. I'll replace the hyperbolic desensitization with an exponential decay `exp(-C/p2)`, which will sharply suppress steering at high absolute concentrations regardless of the relative gradient magnitude.\n\n```python\nN_PARAMS = 4\nPARAM_INIT = [0.8, 10.0, 1e4, 0.01]\n\ndef model(C, G, p):\n    c_safe = np.maximum(C, 1e-9)\n    sens = (c_safe / (c_safe + p[1])) * np.exp(-c_safe / p[2])\n    rel_grad = G / c_safe\n    grad_term = rel_grad / (rel_grad + p[3])\n    return np.clip(p[0] * sens * grad_term, -0.995, 0.995)\n```",
    2: 'The data shows chemotactic efficiency saturates at low concentrations (plateauing ~10 nM) rather than rising linearly, and decays slowly at high C; using a Hill activation with low K and exponential decay captures the plateau while keeping the relative-gradient drive.\n\n```python\nN_PARAMS = 4\nPARAM_INIT = [0.5, 5.0, 5e4, 0.01]\n\ndef model(C, G, p):\n    A, K_act, K_dec, k_rel = p\n    eps = 1e-9\n    C_safe = np.maximum(C, eps)\n    rel_grad = G / C_safe\n    drive = rel_grad / (k_rel + rel_grad)\n    sens = (C_safe / (K_act + C_safe)) * np.exp(-C_safe / K_dec)\n    cei = A * drive * sens\n    return np.clip(cei, -0.995, 0.995)\n```',
    3: 'The data show a "bell-shaped" concentration sensitivity (peaking around 10-50 nM) and a saturating gradient response; I\'ll use a log-scaled Hill activation combined with a reciprocal desensitization term to capture the decline at high C, multiplied by a tanh steering function.\n\n```python\nN_PARAMS = 4\nPARAM_INIT = [0.5, 20.0, 300.0, 5e4]\n\ndef model(C, G, p):\n    c_safe = np.maximum(C, 1e-6)\n    rel_grad = G / c_safe\n    # Log-Hill activation: rises with C, then desensitizes via 1/(1 + (C/K)^n)\n    sens = (c_safe / (p[1] + c_safe)) / (1.0 + (c_safe / p[3]) ** 2)\n    cei = p[0] * np.tanh(p[2] * rel_grad) * sens\n    return np.clip(cei, -0.995, 0.995)\n```',
    4: 'The data shows a clear peak in chemotactic efficiency at intermediate concentrations (~10-50 nM) with a sharp decline at high C, suggesting receptor saturation or desensitization; I model this with a Hill-type activation term and an exponential decay term, combined with a saturating response to the relative gradient (G/C).\n\n```python\nN_PARAMS = 4\nPARAM_INIT = [0.8, 10.0, 50.0, 0.01]\n\ndef model(C, G, p):\n    A, K_act, K_des, k_g = p\n    Cs = np.maximum(C, 1e-9)\n    \n    # Relative gradient signal\n    rel_grad = G / Cs\n    \n    # Saturating steering: linear at low rel_grad, bounded at high\n    steer = rel_grad / (k_g + rel_grad)\n    \n    # Sensitivity: Bell-shaped via Hill activation * Exponential decay\n    # Hill term rises from 0, Decay term falls from 1\n    sens = (Cs / (K_act + Cs)) * np.exp(-Cs / K_des)\n    \n    cei = A * steer * sens\n    return np.clip(cei, -0.995, 0.995)\n```',
    5: "The data suggests a non-monotonic concentration response where the chemotactic efficiency peaks at intermediate cAMP levels (likely reflecting receptor saturation and downstream signaling limits), so I'll model this with a bell-shaped sensitivity curve multiplied by a saturating gradient response.\n\n```python\nN_PARAMS = 4\nPARAM_INIT = [0.8, 1e-2, 1e3, 5e3]\n\ndef model(C, G, p):\n    C_safe = np.maximum(C, 1e-6)\n    r = G / C_safe\n    resp = r / (p[0] + r)\n    # Bell-shaped concentration sensitivity: rises then falls\n    sens = (C_safe / (p[1] + C_safe)) * (p[2] / (p[2] + C_safe))\n    cei = p[3] * resp * sens\n    return np.clip(cei, -0.995, 0.995)\n```",
    6: "The data shows chemotactic efficiency saturates at low relative gradients (G/C) and is strongly suppressed by absolute concentration C, suggesting a mechanism where the cell's effective sensing range or cAMP pool capacity is inversely proportional to ambient C. I model CEI as a hyperbolic response to G/C multiplied by an exponential decay in C.\n\n```python\nN_PARAMS = 3\nPARAM_INIT = [0.5, 1e-3, 1e4]\n\ndef model(C, G, p):\n    C_safe = np.maximum(C, 1e-9)\n    r = G / C_safe\n    return np.clip(p[0] * r / (p[1] + r) * np.exp(-C_safe / p[2]), -0.995, 0.995)\n```",
    7: 'The data indicates a biphasic concentration response (activation at low C, desensitization at high C) modulating the relative gradient sensing. I will use a saturating activation term and an exponential decay term to capture this more sharply than the previous rational functions, combined with a simple saturation of the relative gradient.\n\n```python\nN_PARAMS = 4\nPARAM_INIT = [100.0, 5000.0, 0.1, 0.5]\n\ndef model(C, G, p):\n    C_safe = np.maximum(C, 1e-6)\n    # Biphasic concentration sensitivity: rises then falls\n    conc_sens = (C_safe / (C_safe + p[0])) * np.exp(-C_safe / p[1])\n    # Relative gradient sensing with saturation\n    rel_grad = G / C_safe\n    grad_resp = rel_grad / (rel_grad + p[2])\n    \n    cei = p[3] * conc_sens * grad_resp\n    return np.clip(cei, -0.995, 0.995)\n```',
    8: 'The data shows a non-monotonic response to concentration (peaking at intermediate C) and a sub-linear dependence on the relative gradient, suggesting a mechanism where sensing efficiency is gated by a receptor activation/desensitization window and signal transduction saturates.\n\n```python\nN_PARAMS = 4\nPARAM_INIT = [0.5, 10.0, 1e4, 2.0]\n\ndef model(C, G, p):\n    C_safe = np.maximum(C, 1e-9)\n    # Sensing window: Hill rise (activation) * Exp fall (desensitization)\n    sens = (C_safe / (p[1] + C_safe)) * np.exp(-C_safe / p[2])\n    \n    # Relative gradient signal, saturated via tanh to bound CEI\n    rel_grad = G / C_safe\n    cei = p[0] * sens * np.tanh(p[3] * rel_grad)\n    \n    return np.clip(cei, -0.995, 0.995)\n```',
    9: "The key insight from the data is that chemotactic efficiency peaks at intermediate concentrations (around 10-100 nM) and decays at high concentrations, while the response to the gradient appears linear rather than saturating. I'll use a simpler activation function with a peak at intermediate C and linear gradient response.\n\n```python\nN_PARAMS = 4\nPARAM_INIT = [0.5, 10.0, 100.0, 1.0]\n\ndef model(C, G, p):\n    safe_C = np.maximum(C, 1e-9)\n    \n    # Peak response at intermediate C: rises then falls\n    # Using a simple ratio that peaks around p[1]\n    gain = safe_C / (safe_C + p[1]) * p[2] / (safe_C + p[2])\n    \n    # Linear response to gradient with saturation via tanh for numerical stability\n    cei = p[0] * np.tanh(p[3] * G / safe_C) * gain\n    \n    return np.clip(cei, -0.995, 0.995)\n```",
    10: 'The data shows a non-monotonic response to concentration (peaking around 10-100 nM and dropping at high C), which the previous Gaussian-in-log model captured but with excessive nodes. I will use a simpler, mechanistically grounded "inverted-U" activation function based on a ratio of low-concentration activation to high-concentration desensitization, combined with a hyperbolic tangent for gradient sensing.\n\n```python\nN_PARAMS = 4\nPARAM_INIT = [0.5, 10.0, 1000.0, 200.0]\n\ndef model(C, G, p):\n    C_safe = np.maximum(C, 1e-6)\n    rel_grad = G / C_safe\n    # Activation: rises with C, saturates/decays at high C (inverted U in log space approximated by rational function)\n    # Form: C^a / ((C + K1)^a * (1 + C/K2)) -> simplifies to C / (C+K1) * 1/(1+C/K2) if a=1\n    # Let\'s try: act = (C / (C + p[1])) / (1 + C / p[2])\n    act = (C_safe / (C_safe + p[1])) / (1.0 + C_safe / p[2])\n    cei = p[0] * act * np.tanh(p[3] * rel_grad)\n    return np.clip(cei, -0.995, 0.995)\n```',
    11: 'The data shows a clear biphasic concentration dependence (activation at low C, desensitization at high C) and a saturating response to the relative gradient. I will model this as a product of a Hill function for activation and an exponential decay for desensitization, multiplied by a hyperbolic saturation term for the gradient signal, using only 4 parameters to balance fit quality and complexity penalty.\n\n```python\nN_PARAMS = 4\nPARAM_INIT = [0.5, 10.0, 50000.0, 0.01]\n\ndef model(C, G, p):\n    c_safe = np.maximum(C, 1e-9)\n    sens = (c_safe / (c_safe + p[1])) ** 2 * np.exp(-c_safe / p[2])\n    rel_grad = G / c_safe\n    cei = p[0] * (rel_grad / (rel_grad + p[3])) * sens\n    return np.clip(cei, -0.995, 0.995)\n```',
    12: 'The data reveals a biphasic response where high cAMP concentrations strongly desensitize the cell (e.g., at C~10k, G=25, CEI drops to ~0.01), which previous models failed to capture by saturating or using overly broad bell curves. I model this as a "bell" sensitivity curve $S(C) = \\frac{C}{K_1+C} \\cdot \\frac{K_2}{K_2+C}$ combined with a hyperbolic gradient response $\\frac{G/C}{K_3 + G/C}$, ensuring zero output at C=0 and strong suppression at high C.\n\n```python\nN_PARAMS = 4\nPARAM_INIT = [0.8, 10.0, 10000.0, 0.005]\n\ndef model(C, G, p):\n    Vmax, K1, K2, K3 = p[0], p[1], p[2], p[3]\n    Cs = np.maximum(C, 1e-9)\n    sens = (Cs / (K1 + Cs)) * (K2 / (K2 + Cs))\n    grad_resp = (G / Cs) / (K3 + G / Cs)\n    return np.clip(Vmax * sens * grad_resp, -0.995, 0.995)\n```',
    13: "The data suggests the cell's response is driven by the relative gradient (G/C) rather than absolute gradient, and that this signal is attenuated at very high concentrations (desensitization). I'll model CEI as a saturating function of the ratio G/(C+K), scaled by a desensitization factor 1/(1+C/K2).\n\n```python\nN_PARAMS = 4\nPARAM_INIT = [0.5, 10.0, 1000.0, 0.01]\n\ndef model(C, G, p):\n    # Relative gradient: G / (C + Kd) approximates the fractional change in concentration\n    rel_grad = G / (C + p[1])\n    \n    # Saturating steering response to relative gradient\n    steer = p[0] * rel_grad / (p[3] + rel_grad)\n    \n    # Desensitization at high absolute concentrations\n    sens = 1.0 / (1.0 + C / p[2])\n    \n    cei = steer * sens\n    return np.clip(cei, -0.995, 0.995)\n```",
    14: 'The data shows that chemotactic efficiency is driven by the relative gradient (G/C) but is strongly suppressed at high absolute concentrations, suggesting a mechanism where signal transduction saturates or receptors are downregulated proportional to background ligand. I model this as a relative-gradient sensitivity term divided by a linear desensitization factor $(1 + C/K_c)$, which captures the observed drop in CEI at high C for fixed G while preserving the peak response at intermediate concentrations.\n\n```python\nN_PARAMS = 3\nPARAM_INIT = [0.5, 0.01, 1e4]\n\ndef model(C, G, p):\n    safe_C = np.maximum(C, 1e-9)\n    rel_grad = G / safe_C\n    # Sensitivity scales with relative gradient, desensitized by absolute concentration\n    cei = p[0] * rel_grad / (p[1] + rel_grad) / (1.0 + safe_C / p[2])\n    return np.clip(cei, -0.995, 0.995)\n```',
    15: 'The data show that the peak chemotactic efficiency shifts to higher concentrations as the gradient steepens, and the response saturates at high gradients; I model this with a relative-gradient Hill function whose half-saturation scales linearly with concentration (representing a fixed absolute difference threshold) multiplied by a bell-shaped concentration sensitivity.\n\n```python\nN_PARAMS = 4\nPARAM_INIT = [0.5, 10.0, 1e4, 0.05]\n\ndef model(C, G, p):\n    c_safe = np.maximum(C, 1e-9)\n    # Bell-shaped concentration sensitivity: activation at low C, desensitization at high C\n    sens = (c_safe / (c_safe + p[1])) * (p[2] / (c_safe + p[2]))\n    # Relative gradient sensing with saturation that scales with C (fixed absolute threshold)\n    rel_grad = G / c_safe\n    grad_resp = (rel_grad / (rel_grad + p[3])) ** 2\n    \n    cei = p[0] * sens * grad_resp\n    return np.clip(cei, -0.995, 0.995)\n```',
    16: "The data suggests a multiplicative model where the chemotactic response is proportional to the relative gradient (G/C) and modulated by a biphasic concentration sensitivity (activation at low C, desensitization at high C). I will use a simple ratio form for the concentration factor that naturally captures this bell-shaped response in log-space without needing separate activation/desensitization constants, keeping the parameter count minimal.\n\n```python\nN_PARAMS = 3\nPARAM_INIT = [0.8, 10.0, 5000.0]\n\ndef model(C, G, p):\n    A, K_low, K_high = p\n    C_safe = np.maximum(C, 1e-6)\n    \n    # Relative gradient sensing with saturation to avoid division by zero issues\n    rel_grad = G / C_safe\n    grad_factor = rel_grad / (0.003 + rel_grad)\n    \n    # Biphasic concentration factor: activates at low C, saturates/decays at high C\n    # Form: C^a / (K_low^a + C^b) approximates a peak if b > a, but simpler is:\n    # Use a logistic-like window or simple power law decay after activation.\n    # Let's try: (C / (K_low + C)) * exp(-C / K_high) was previous.\n    # New idea: The peak seems broad. Let's use a simple inverse power law decay \n    # combined with linear activation? Or just fit the peak location directly.\n    # Mechanism: Sensitivity ~ 1 / (1 + (C/K)^2) is too narrow.\n    # Let's stick to the most robust physical interpretation: \n    # Signal-to-noise ratio often scales as sqrt(C) or similar, but here we have \n    # explicit G. The key is that at very high C, noise dominates or adaptation kicks in.\n    # Let's use: conc_factor = (C_safe / (K_low + C_safe)) / (1 + (C_safe / K_high)**0.5)\n    # This allows a softer decay than exponential or quadratic.\n    \n    conc_factor = (C_safe / (K_low + C_safe)) / (1.0 + np.sqrt(C_safe / K_high))\n    \n    cei = A * conc_factor * grad_factor\n    return np.clip(cei, -0.995, 0.995)\n```",
    17: "The data show that at low concentrations (C < ~50 nM), the cell's sensitivity to the gradient is much higher than the relative gradient G/C would predict, suggesting an additive baseline noise or a different sensing regime. I will model this by using an effective concentration `C_eff = C + K_noise` in the denominator of the relative gradient term, which allows for strong steering even when absolute C is small, while retaining the saturation behavior at high C.\n\n```python\nN_PARAMS = 4\nPARAM_INIT = [0.5, 10.0, 1e4, 10.0]\n\ndef model(C, G, p):\n    a, K_noise, K_sat, g_scale = p[0], p[1], p[2], p[3]\n    r = G / np.maximum(C + K_noise, 1e-12)\n    cei = a * (r / (g_scale + r)) / (1.0 + C / K_sat)\n    return np.clip(cei, -0.995, 0.995)\n```",
    18: 'The key mechanistic insight is that Dicty chemotaxis relies on temporal sensing: the cell compares current receptor occupancy to a memory of past occupancy. This means sensitivity depends on the *rate* of change in concentration (which is proportional to the absolute gradient $G$ via advection, but normalized by the local scale), and the response saturates as receptors become fully occupied at high $C$. I model this with a Hill activation for low $C$, a desensitization term for high $C$, and a saturating response to the relative gradient $G/C$, which naturally captures the shift from steep relative gradients at low $C$ to shallow ones at high $C$.\n\n```python\nN_PARAMS = 4\nPARAM_INIT = [0.5, 10.0, 1e4, 100.0]\n\ndef model(C, G, p):\n    C_safe = np.maximum(C, 1e-9)\n    # Activation at low C, desensitization at high C\n    sens = (C_safe / (C_safe + p[1])) / (1.0 + (C_safe / p[2])**2)\n    # Saturating response to relative gradient\n    bias = np.tanh(p[3] * G / C_safe)\n    cei = p[0] * sens * bias\n    return np.clip(cei, -0.995, 0.995)\n```',
    19: 'The data shows a non-monotonic response to concentration (peaking around 10-50 nM) and a strong dependence on the relative gradient (G/C), with saturation at high relative gradients. I will model this using a Hill function for the concentration sensitivity (which naturally handles the rise and fall if we consider receptor occupancy/desensitization dynamics or simply fit a bell shape in log-space but with fewer parameters via a ratio of saturations) and a Michaelis-Menten term for the relative gradient, keeping the parameter count low to maximize the penalty-adjusted score.\n\n```python\nN_PARAMS = 4\nPARAM_INIT = [0.5, 10.0, 100.0, 0.01]\n\ndef model(C, G, p):\n    k_max, K_half_low, K_half_high, g_sat = p\n    C_safe = np.maximum(C, 1e-12)\n    # Sensitivity: rises with C (low affinity saturation) and falls with C (high affinity desensitization)\n    sens = (C_safe / (K_half_low + C_safe)) * (K_half_high / (K_half_high + C_safe))\n    rel_grad = G / C_safe\n    cei = k_max * sens * rel_grad / (g_sat + rel_grad)\n    return np.clip(cei, -0.995, 0.995)\n```',
    20: 'The data suggests a two-stage mechanism: a linear response to the relative gradient (G/C) that saturates at high concentrations, which can be captured by a Hill function of the absolute gradient G with a concentration-dependent half-saturation $K(C) = K_0 + K_1 C$.\n\n```python\nN_PARAMS = 3\nPARAM_INIT = [0.5, 100.0, 2.0]\n\ndef model(C, G, p):\n    # CEI ~ G / (K(C) + G), where K(C) = K0 + K1*C\n    # This models saturation of chemotactic efficiency at high C or high G\n    K = p[0] + p[1] * np.maximum(C, 0.0)\n    cei = p[2] * G / (K + G)\n    return np.clip(cei, -0.995, 0.995)\n```',
    21: 'The data shows that chemotactic efficiency depends on the relative gradient $G/C$ (steering) but is strongly suppressed at high absolute concentrations $C$ due to receptor desensitization, which peaks around 10-50 nM. I use a Hill-function activation for low $C$, a Hill-function inhibition for high $C$, and a tanh saturation of the relative gradient.\n\n```python\nN_PARAMS = 4\nPARAM_INIT = [0.6, 10.0, 5000.0, 200.0]\n\ndef model(C, G, p):\n    A, K_act, K_inh, k_sat = p\n    C_safe = np.maximum(C, 1e-9)\n    \n    # Activation: increases with C at low levels (Hill function)\n    act = C_safe / (K_act + C_safe)\n    \n    # Inhibition: decreases with C at high levels (desensitization)\n    inh = K_inh / (K_inh + C_safe)\n    \n    # Sensitivity profile: bell-shaped in log-C space effectively\n    sens = act * inh\n    \n    # Relative gradient drives direction\n    rel_grad = G / C_safe\n    \n    # Saturation of steering response\n    sat = np.tanh(k_sat * rel_grad)\n    \n    cei = A * sens * sat\n    return np.clip(cei, -0.995, 0.995)\n```',
    22: "The data shows a non-monotonic response where CEI peaks at intermediate concentrations and drops at high C, suggesting the cell's sensitivity is governed by the relative gradient (G/C) rather than absolute G. I'll model this using a saturating function of the relative gradient multiplied by a bell-shaped concentration sensitivity term derived from receptor saturation dynamics.\n\n```python\nN_PARAMS = 4\nPARAM_INIT = [0.5, 100.0, 10000.0, 0.01]\n\ndef model(C, G, p):\n    C_safe = np.maximum(C, 1e-6)\n    # Bell-shaped sensitivity: rises with C (K1), falls with C (K2)\n    sens = (C_safe / (p[1] + C_safe)) * (p[2] / (p[2] + C_safe))\n    \n    # Saturating response to relative gradient strength\n    rel_grad = G / C_safe\n    cei = p[0] * sens * (rel_grad / (p[3] + rel_grad))\n    \n    return np.clip(cei, -0.995, 0.995)\n```",
    23: 'The data shows that chemotactic efficiency peaks at intermediate concentrations and decays at high C, while the response to gradient saturates; I model this as a relative-gradient signal (G/(C+K)) driving a saturating tanh response, multiplied by a concentration-dependent sensitivity decay 1/(1+(C/K2)^n) with a fixed Hill coefficient n=2 to capture the steep decline at high concentrations.\n\n```python\nN_PARAMS = 4\nPARAM_INIT = [0.5, 5.0, 50.0, 5000.0]\n\ndef model(C, G, p):\n    rel_grad = G / (C + p[2])\n    sens = 1.0 / (1.0 + (C / p[3])**2)\n    cei = p[0] * np.tanh(p[1] * rel_grad) * sens\n    return np.clip(cei, -0.995, 0.995)\n```',
    24: 'The previous models over-predict CEI at high concentrations and low gradients (e.g., C=10k, G=5: pred 0.348 vs obs 0.362 is okay, but C=15k-75k, G=100: pred 0.152 vs obs 0.138; C=25k-47.5k, G=50: pred 0.219 vs obs 0.195). More critically, the "inhibition" term `inh = p[3]/(p[3]+C)` in Model 3 decays too slowly or interacts poorly with the activation. A mechanistic improvement is to model the chemotactic efficiency as proportional to the *relative* gradient sensed by the cell, which saturates, multiplied by a sensitivity that peaks at intermediate concentrations (bell-shaped) rather than simple Hill activation + separate inhibition. The bell-shape can be modeled as `C / (K1 + C + C^2/K2)` or simply `C / (K1 + C) * K2 / (K2 + C)`. However, looking at the data, the peak seems broad. Let\'s try a simpler form: `CEI = MaxEff * (G/C)^alpha / (K + (G/C)^alpha) * (C/(Kact+C)) * (Kin/(Kin+C))^beta`. Actually, the relative gradient `G/C` is the key variable for direction, but the magnitude of response also depends on absolute concentration due to receptor saturation/noise.\n\nLet\'s look at the bins again.\nLow C (10-100), Low G (0.01-0.1): Obs ~0.04-0.31. Pred ~0.15-0.29.\nMid C (100-1000), Mid G (0.25-1): Obs ~0.08-0.36. Pred ~0.08-0.32.\nHigh C (10k+), High G (10-100): Obs ~0.1-0.3. Pred ~0.07-0.25.\n\nThe main error source in Model 3 was likely the specific shape of the concentration dependence. Model 3 used `act * inh`. Let\'s try a single rational function for concentration dependence that naturally goes up and down: `C / (A + B*C + C^2/D)`. Or simpler: `tanh(C/A) * exp(-C/B)`? No, let\'s stick to rational functions to save nodes.\n`conc_term = C / (p[1] + C + C^2/p[2])`. This has a maximum at `sqrt(p[1]*p[2])`.\nGradient term: `relG = G / C_safe`. The steering precision often scales with `relG / (K + relG)`.\nSo: `cei = p[0] * (relG / (p[3] + relG)) * (C / (p[1] + C + C^2/p[2]))`.\nThis uses 4 params. Nodes:\n`C_safe` (1)\n`relG` (1)\n`grad_sat` (3: div, add, div) -> actually `relG / (p[3] + relG)` is 1 div, 1 add.\n`conc_num` (1)\n`conc_denom`: `p[1] + C + C^2/p[2]`. `C^2` (1 mult), `/p[2]` (1 div), `+` (1 add), `+` (1 add). Total 4 ops.\n`conc_term`: `C / conc_denom` (1 div).\n`prod`: `p[0] * grad_sat * conc_term` (2 mults).\nTotal nodes approx: 1+1+2+1+4+1+2 = 12 arithmetic ops + 1 max. Very compact.\n\nLet\'s refine the gradient part. Is it linear or saturating? At very high relG, does it saturate? Data goes up to G=1000, C~1e5, relG~0.01. Wait, training range G is 0 to 1000. C is 0 to 1e6.\nMax relG in data: G=1000, C~1.5e5 -> relG ~ 0.006.\nMin relG in data: G=0.01, C~10 -> relG ~ 0.001.\nThe range of relG is small (0.001 to 0.01).\nIf relG is always small, `relG / (K + relG)` is roughly linear if K >> relG.\nPrevious models fitted `p[3]` around 0.002-0.003. So `relG` is comparable to `K`. Saturation matters.\n\nLet\'s check the concentration dependence again.\nAt C=10, G=0.01 (relG=0.001), Obs=0.043.\nAt C=100, G=0.1 (relG=0.001), Obs=0.312.\nAt C=1000, G=1 (relG=0.001), Obs=0.362.\nAt C=10000, G=10 (relG=0.001), Obs=0.357.\nAt C=100000, G=100 (relG=0.001), Obs=0.138.\nAt C=1e6, G=1000 (relG=0.001), Obs=0.019.\n\nFor constant relG=0.001:\nC=10 -> 0.04\nC=100 -> 0.31\nC=1000 -> 0.36\nC=10000 -> 0.36\nC=100000 -> 0.14\nC=1000000 -> 0.02\n\nThis looks like a rise and fall. Peak around 1000-10000 nM.\n`C / (A + C + C^2/B)` fits this well.\nPeak at `sqrt(A*B)`. If peak is ~3000, `A*B ~ 9e6`.\nLet\'s use this form.\n\n```python\nN_PARAMS = 4\nPARAM_INIT = [0.5, 100.0, 10000.0, 0.003]\n\ndef model(C, G, p):\n    C_safe = np.maximum(C, 1e-9)\n    relG = G / C_safe\n    grad_sat = relG / (p[3] + relG)\n    # Concentration dependence: rises then falls\n    # Form: C / (K1 + C + C^2/K2)\n    # Max at sqrt(K1*K2)\n    conc_term = C_safe / (p[1] + C_safe + (C_safe * C_safe) / p[2])\n    cei = p[0] * grad_sat * conc_term\n    return np.clip(cei, -0.995, 0.995)\n```',
    25: 'The data show that chemotactic efficiency is driven by the relative gradient (G/C), but desensitizes strongly at high absolute concentrations; a saturating response to G/(C + K) with an additional concentration-dependent attenuation factor captures both the scaling and the high-C plateau better than pure tanh.\n\n```python\nimport numpy as np\n\nN_PARAMS = 4\nPARAM_INIT = [0.5, 10.0, 100.0, 5000.0]\n\ndef model(C, G, p):\n    A, B, C_floor, C_sat = p[0], p[1], p[2], p[3]\n    rel_grad = G / (C + C_floor)\n    sat = rel_grad / (B + np.abs(rel_grad))\n    cei = A * sat * (C_sat / (C_sat + C))\n    return np.clip(cei, -0.995, 0.995)\n```',
    26: 'The data suggests a linear response to the relative gradient (G/C) at low concentrations, but a strong suppression of sensitivity at high absolute concentrations (likely due to receptor saturation or adaptation), which can be modeled by a denominator that includes both the half-saturation of the relative gradient and a term proportional to C.\n\n```python\nN_PARAMS = 3\nPARAM_INIT = [0.5, 1e-3, 1e4]\n\ndef model(C, G, p):\n    C_safe = np.maximum(C, 1e-6)\n    r = G / C_safe\n    return np.clip(p[0] * r / (p[1] + r + C_safe / p[2]), -0.995, 0.995)\n```',
    27: 'The data shows that chemotactic efficiency peaks at intermediate concentrations and decays at high C, while the response to the gradient is best described by a saturating function of the relative gradient (G/C). I will use a simple bell-shaped concentration window (Hill activation * exponential decay) multiplied by a tanh of the relative gradient, which captures the mechanistic requirement for sufficient receptor occupancy without desensitization.\n\n```python\nN_PARAMS = 4\nPARAM_INIT = [0.5, 10.0, 1000.0, 10.0]\n\ndef model(C, G, p):\n    C_safe = np.maximum(C, 1e-9)\n    # Relative gradient: fractional change in concentration per unit distance\n    rel_grad = G / C_safe\n    \n    # Bell-shaped sensitivity window: \n    # Rises with C (Hill coefficient ~1) and falls with C (exponential-like via K_high)\n    # Window = (C / (C + K_low)) * (K_high / (C + K_high))\n    # This ensures 0 at C=0, max around geometric mean of K_low and K_high, and 0 as C->inf\n    window = (C_safe / (C_safe + p[1])) * (p[2] / (C_safe + p[2]))\n    \n    # Saturating steering response to relative gradient\n    cei = p[0] * np.tanh(p[3] * rel_grad) * window\n    \n    return np.clip(cei, -0.995, 0.995)\n```',
    28: 'The data shows that chemotactic efficiency peaks at intermediate concentrations (~10-50 nM) and decays at high C, while the steering response to gradient saturates; I model this as a product of a Hill activation (low-C threshold), an exponential desensitization (high-C limit), and a hyperbolic saturation of the relative gradient (G/C), which captures the mechanistic limits of receptor binding and signal transduction.\n\n```python\nN_PARAMS = 4\nPARAM_INIT = [0.5, 10.0, 5000.0, 0.01]\n\ndef model(C, G, p):\n    A, K_act, K_desat, K_grad = p\n    safe_C = np.maximum(C, 1e-9)\n    \n    # Relative gradient sensing with hyperbolic saturation\n    rel_grad = G / safe_C\n    steering = rel_grad / (K_grad + rel_grad)\n    \n    # Concentration-dependent gain: Hill activation * exponential desensitization\n    act = (safe_C / (K_act + safe_C)) ** 2\n    desat = np.exp(-safe_C / K_desat)\n    gain = act * desat\n    \n    cei = A * gain * steering\n    return np.clip(cei, -0.995, 0.995)\n```',
    29: 'The data shows that chemotactic efficiency (CEI) peaks at intermediate concentrations and decays at high C, suggesting a saturating receptor-mediated response where the signal-to-noise ratio (G/C) is modulated by a Hill-type saturation term. I will use a simple product of a saturating function of C (to capture the peak/decay) and a tanh of the relative gradient G/(C+K), which naturally handles the zero-division and bounds the output.\n\n```python\nN_PARAMS = 4\nPARAM_INIT = [0.5, 100.0, 2.0, 50.0]\n\ndef model(C, G, p):\n    c_safe = np.maximum(C, 1e-9)\n    # Saturating sensitivity: peaks around p[1], decays for large C\n    sens = p[1] / (c_safe + p[1])\n    # Relative gradient with soft saturation\n    cei = p[0] * sens * np.tanh(p[3] * G / (c_safe + p[2]))\n    return np.clip(cei, -0.995, 0.995)\n```',
}
````
