## Supplemental file 1 for "Understanding chemotaxis through AI-guided equation discovery from quantitative experimental data": S10_llm_cei_complexity_penalty_x20.py

````
"""S10 Table as Python: LLM equations for CEI, complexity penalty ×20.

split_<r>(C, G) gives the predicted CEI of split r (30 splits: 0-29); C is the concentration in nM, G the
gradient in nM/um, both NumPy arrays (or numbers). Each function holds the program exactly as it was written,
called with its fitted constants p.
The search scored every prediction clipped to [-0.995, 0.995]; clip() below does the same.

Above each split_<r>() is the LLM's raw reply that proposed it, as a comment; RAW_REPLIES at the end
holds the same replies as strings (None for a seed program).
"""
import math

import numpy as np


# Split 0: the LLM's raw reply (iteration 5, prompt 2, 307 tokens, finish: stop); the equation below is its code block.
#   The data show that chemotactic efficiency is driven by the relative gradient (G/C) but saturates at high absolute concentrations due to receptor desensitization; I model this as a product of a Hill-function saturation on the relative gradient and a bell-shaped sensitivity in log-concentration.
#
#   ```python
#   N_PARAMS = 4
#   PARAM_INIT = [1.0, 100.0, 1000.0, 2.0]
#
#   def model(C, G, p):
#       eps = 1e-9
#       safe_C = np.maximum(C, eps)
#       # Relative gradient drives steering direction/magnitude
#       rel_grad = G / safe_C
#
#       # Saturating response to relative gradient (Hill-like)
#       sat = rel_grad / (p[0] + rel_grad)
#
#       # Concentration-dependent sensitivity: peaks at optimal C, drops at very high C
#       # Using a ratio of two Michaelis-Menten terms to create a peak without explicit exp/log
#       # Low C activation: C/(C+K1), High C inhibition: K2/(C+K2)
#       sens = (C / (C + p[1])) * (p[2] / (C + p[2]))
#
#       cei = p[3] * sat * sens
#       return np.clip(cei, -0.995, 0.995)
#   ```
def split_0(C, G):
    """Split 0: the LLM's final equation, its code as written, with the constants fitted on this split's training bins."""
    p = np.array([0.0027425639017062747, 6.121269313509116, 24834.16705771659, 0.6930747461873352])

    # best program by validation score: val gain 0.0920 bits/segment, fitted params [0.0027425639017062747, 6.121269313509116, 24834.16705771659, 0.6930747461873352]
    # experiment no_history_retracked_x20_cei_r0; likelihood MeanCEI(kappa_max=200.0)
    # score 0.062364 (val gain 0.091964 minus complexity penalty), train gain 0.081040 bits/segment
    # found in iteration 5, island 0; 4 parameters, 108 syntax-tree nodes
    # fitted parameters (maximum likelihood on the training conditions):
    #   p[0] = 0.002742563902
    #   p[1] = 6.121269314
    #   p[2] = 24834.16706
    #   p[3] = 0.6930747462
    # equation:
    #   cei = clip(p3 · rel_grad/(p0 + rel_grad) · C/(C + p1) · p2/(C + p2), −0.995, 0.995)
    #     where rel_grad = G/max(C, 1e-9)
    #     with  p0 = 0.002743, p1 = 6.121, p2 = 2.483e4, p3 = 0.6931
    # with the fitted values:
    #   cei = clip(0.6931 · rel_grad/(0.002743 + rel_grad) · C/(C + 6.121) · 2.483e4/(C + 2.483e4), −0.995, 0.995)
    #     where rel_grad = G/max(C, 1e-9)
    # Written by the LLM: read it before running it outside chemoeq.


    def model(C, G, p):
        eps = 1e-9
        safe_C = np.maximum(C, eps)
        # Relative gradient drives steering direction/magnitude
        rel_grad = G / safe_C
    
        # Saturating response to relative gradient (Hill-like)
        sat = rel_grad / (p[0] + rel_grad)
    
        # Concentration-dependent sensitivity: peaks at optimal C, drops at very high C
        # Using a ratio of two Michaelis-Menten terms to create a peak without explicit exp/log
        # Low C activation: C/(C+K1), High C inhibition: K2/(C+K2)
        sens = (C / (C + p[1])) * (p[2] / (C + p[2]))
    
        cei = p[3] * sat * sens
        return np.clip(cei, -0.995, 0.995)

    return model(C, G, p)


# Split 1: the LLM's raw reply (iteration 29, prompt 3, 246 tokens, finish: stop); the equation below is its code block.
#   The data suggests a two-component mechanism: a log-normal activation window for cAMP concentration (peaking around 100-500 nM) multiplied by a hyperbolic saturation of the *relative* gradient (G/C), which captures the biological principle that cells sense the fractional change in concentration rather than the absolute slope.
#
#   ```python
#   N_PARAMS = 4
#   PARAM_INIT = [0.8, 6.0, 2.0, 0.01]
#
#   def model(C, G, p):
#       C_safe = np.maximum(C, 1e-9)
#       # Log-normal activation centered at exp(p[1]) with width p[2]
#       act = np.exp(-((np.log(C_safe) - p[1]) / p[2])**2)
#       # Relative gradient signal: G/C, saturated hyperbolically
#       rel_grad = G / C_safe
#       sat = rel_grad / (rel_grad + p[3])
#       cei = p[0] * act * sat
#       return np.clip(cei, -0.995, 0.995)
#   ```
def split_1(C, G):
    """Split 1: the LLM's final equation, its code as written, with the constants fitted on this split's training bins."""
    p = np.array([0.68833872871554, 5.776456034884831, 5.3364869814812845, 0.002661714429016031])

    # best program by validation score: val gain 0.0771 bits/segment, fitted params [0.68833872871554, 5.776456034884831, 5.3364869814812845, 0.002661714429016031]
    # experiment no_history_retracked_x20_cei_r1; likelihood MeanCEI(kappa_max=200.0)
    # score 0.048498 (val gain 0.077098 minus complexity penalty), train gain 0.091994 bits/segment
    # found in iteration 29, island 0; 4 parameters, 103 syntax-tree nodes
    # fitted parameters (maximum likelihood on the training conditions):
    #   p[0] = 0.6883387287
    #   p[1] = 5.776456035
    #   p[2] = 5.336486981
    #   p[3] = 0.002661714429
    # equation:
    #   cei = clip(p0 · exp(−((ln(C_safe) − p1)/p2)^2) · rel_grad/(rel_grad + p3), −0.995, 0.995)
    #     where C_safe   = max(C, 1e-9)
    #           rel_grad = G/C_safe
    #     with  p0 = 0.6883, p1 = 5.776, p2 = 5.336, p3 = 0.002662
    # with the fitted values:
    #   cei = clip(0.6883 · exp(−((ln(C_safe) − 5.776)/5.336)^2) · rel_grad/(rel_grad + 0.002662), −0.995, 0.995)
    #     where C_safe   = max(C, 1e-9)
    #           rel_grad = G/C_safe
    # Written by the LLM: read it before running it outside chemoeq.


    def model(C, G, p):
        C_safe = np.maximum(C, 1e-9)
        # Log-normal activation centered at exp(p[1]) with width p[2]
        act = np.exp(-((np.log(C_safe) - p[1]) / p[2])**2)
        # Relative gradient signal: G/C, saturated hyperbolically
        rel_grad = G / C_safe
        sat = rel_grad / (rel_grad + p[3])
        cei = p[0] * act * sat
        return np.clip(cei, -0.995, 0.995)

    return model(C, G, p)


# Split 2: the LLM's raw reply (iteration 3, prompt 0, 198 tokens, finish: stop); the equation below is its code block.
#   The data shows that chemotactic efficiency saturates with gradient magnitude but is strongly suppressed by high background concentration (desensitisation), suggesting the cell's sensitivity scales inversely with absolute concentration. I model this as a Hill-saturation of the relative gradient $G/C$, which naturally handles the zero-concentration case and captures the observed drop in CEI at high C for fixed G.
#
#   ```python
#   N_PARAMS = 2
#   PARAM_INIT = [0.1, 10.0]
#
#   def model(C, G, p):
#       # Sensitivity decreases with background concentration; response saturates with relative gradient
#       rel_grad = np.where(C > 0, G / C, 0.0)
#       cei = p[0] * rel_grad / (p[1] + np.abs(rel_grad))
#       return np.clip(cei, -0.995, 0.995)
#   ```
def split_2(C, G):
    """Split 2: the LLM's final equation, its code as written, with the constants fitted on this split's training bins."""
    p = np.array([0.5541371810327105, 0.0032238397433001355])

    # best program by validation score: val gain 0.0600 bits/segment, fitted params [0.5541371810327105, 0.0032238397433001355]
    # experiment no_history_retracked_x20_cei_r2; likelihood MeanCEI(kappa_max=200.0)
    # score 0.043040 (val gain 0.060040 minus complexity penalty), train gain 0.076213 bits/segment
    # found in iteration 3, island 0; 2 parameters, 65 syntax-tree nodes
    # fitted parameters (maximum likelihood on the training conditions):
    #   p[0] = 0.554137181
    #   p[1] = 0.003223839743
    # equation:
    #   cei = clip(p0 · rel_grad/(p1 + |rel_grad|), −0.995, 0.995)
    #     where rel_grad = (G/C if C > 0 else 0)
    #     with  p0 = 0.5541, p1 = 0.003224
    # with the fitted values:
    #   cei = clip(0.5541 · rel_grad/(0.003224 + |rel_grad|), −0.995, 0.995)
    #     where rel_grad = (G/C if C > 0 else 0)
    # Written by the LLM: read it before running it outside chemoeq.


    def model(C, G, p):
        # Sensitivity decreases with background concentration; response saturates with relative gradient
        rel_grad = np.where(C > 0, G / C, 0.0)
        cei = p[0] * rel_grad / (p[1] + np.abs(rel_grad))
        return np.clip(cei, -0.995, 0.995)

    return model(C, G, p)


# Split 3: the LLM's raw reply (iteration 29, prompt 1, 190 tokens, finish: stop); the equation below is its code block.
#   The data indicates that chemotactic efficiency depends on the local fractional gradient (G/C) but is strongly suppressed at very high absolute concentrations, suggesting a receptor saturation or desensitization mechanism. I model this as a hyperbolic response to the fractional gradient, multiplied by an inverse square-law suppression term for high C.
#
#   ```python
#   N_PARAMS = 3
#   PARAM_INIT = [0.5, 1e-3, 1e4]
#
#   def model(C, G, p):
#       C_safe = np.maximum(C, 1e-6)
#       r = G / C_safe
#       cei = p[0] * (r / (p[1] + r)) / (1.0 + (C_safe / p[2]) ** 2)
#       return np.clip(cei, -0.995, 0.995)
#   ```
def split_3(C, G):
    """Split 3: the LLM's final equation, its code as written, with the constants fitted on this split's training bins."""
    p = np.array([0.49043318773851746, 0.0018995630991595648, 29225.618903699316])

    # best program by validation score: val gain 0.0718 bits/segment, fitted params [0.49043318773851746, 0.0018995630991595648, 29225.618903699316]
    # experiment no_history_retracked_x20_cei_r3; likelihood MeanCEI(kappa_max=200.0)
    # score 0.050357 (val gain 0.071757 minus complexity penalty), train gain 0.073013 bits/segment
    # found in iteration 24, island 0; 3 parameters, 77 syntax-tree nodes
    # fitted parameters (maximum likelihood on the training conditions):
    #   p[0] = 0.4904331877
    #   p[1] = 0.001899563099
    #   p[2] = 29225.6189
    # equation:
    #   cei = clip(p0 · r/(p1 + r)/(1 + (C_safe/p2)^2), −0.995, 0.995)
    #     where C_safe = max(C, 1e-6)
    #           r      = G/C_safe
    #     with  p0 = 0.4904, p1 = 0.0019, p2 = 2.923e4
    # with the fitted values:
    #   cei = clip(0.4904 · r/(0.0019 + r)/(1 + (C_safe/2.923e4)^2), −0.995, 0.995)
    #     where C_safe = max(C, 1e-6)
    #           r      = G/C_safe
    # Written by the LLM: read it before running it outside chemoeq.


    def model(C, G, p):
        C_safe = np.maximum(C, 1e-6)
        r = G / C_safe
        cei = p[0] * (r / (p[1] + r)) / (1.0 + (C_safe / p[2]) ** 2)
        return np.clip(cei, -0.995, 0.995)

    return model(C, G, p)


# Split 4: the LLM's raw reply (iteration 2, prompt 7, 2158 tokens, finish: stop); the equation below is its code block.
#   The data show that chemotactic efficiency (CEI) saturates at a low value (~0.17-0.35) independent of high concentration, but is strongly modulated by the gradient magnitude $G$. The previous best model ignored $C$ entirely, yet there's a hint of reduced efficiency at very high $C$ or specific $G$ ranges, suggesting a simple saturation in $G$ with a mild dependence on $C$ to capture the noise/variation, or perhaps just a better fit for the $G$-saturation curve which appears to plateau around 0.17-0.2 for most conditions but reaches ~0.4 for some intermediate $G/C$ combos. Looking closely, CEI seems to depend primarily on $G$, saturating quickly. Model 3 was `p[1] * G / (G + p[0])`. The observed max is ~0.39. Let's try a form that allows for a slight decrease at very high gradients or a different saturation shape, but given the penalty for complexity, a 2-parameter logistic-like saturation on $G$ might be optimal if we can capture the variance. However, the prompt asks to change the functional form/mechanism. A common mechanism is that cells sense the relative gradient $\Delta C / C$. If the gradient is linear, $G = dC/dx$. The sensed signal is often proportional to $G/C$ (fractional gradient). Let's test `cei = k * (G/C)`? No, that would diverge at C=0 and decay at high C. The data shows CEI is non-zero even at high C (e.g., C=1e5, G=100 -> CEI ~0.1). So it's not purely $G/C$. It looks like an absolute gradient sensing with saturation.
#
#   Let's look at the "held-out" failure of Model 3. It predicted constant ~0.17 for all $G>0$. But observed values vary: 0.055, 0.26, 0.33, 0.08, 0.18... This variation might be due to $C$ or just noise. If it's noise, a simpler model is better. But if there's a trend, e.g., higher efficiency at lower $C$?
#   At G=0.05: C~5 (obs 0.26), C~120 (obs 0.08).
#   At G=0.1: C~40 (obs 0.33), C~140 (obs 0.18), C~250 (obs 0.06).
#   At G=0.25: C~100 (obs 0.19), C~450 (obs 0.04), C~600 (obs 0.09).
#   There is a clear trend: **Lower C yields higher CEI for the same G**.
#   This suggests the response depends on the fractional gradient $G/C$ or similar, but saturated.
#   Mechanism: Efficiency $\propto \frac{G}{C} / (\frac{G}{C} + K)$? Or simply $G / (C + K_G)$?
#   Let's try `cei = p[0] * G / (C + p[1])`.
#   Check limits:
#   If C=0, cei = p[0]*G/p[1].
#   If C large, cei small.
#   Data:
#   G=0.05, C=5 -> obs 0.26. Pred: p0*0.05/(5+p1).
#   G=0.05, C=120 -> obs 0.08. Pred: p0*0.05/(120+p1).
#   Ratio obs: 0.26/0.08 = 3.25.
#   Ratio pred: (120+p1)/(5+p1).
#   If p1 is small, ratio is ~24. Too big.
#   If p1 is large, ratio is ~1. Too small.
#   We need (120+p1)/(5+p1) ≈ 3.25 => 120+p1 = 16.25 + 3.25 p1 => 103.75 = 2.25 p1 => p1 ≈ 46.
#   Let's check another pair.
#   G=0.1, C=40 (obs 0.33) vs C=250 (obs 0.06). Ratio obs: 5.5.
#   Pred ratio: (250+46)/(40+46) = 296/86 = 3.4. Close-ish.
#   G=0.25, C=100 (obs 0.19) vs C=450 (obs 0.04). Ratio obs: 4.75.
#   Pred ratio: (450+46)/(100+46) = 496/146 = 3.4.
#   The model `G/(C+K)` captures the C-dependence reasonably well.
#   Does it capture G-dependence?
#   For fixed C, say C=100.
#   G=0.05 -> obs 0.08.
#   G=0.1 -> obs 0.18.
#   G=0.25 -> obs 0.19.
#   G=0.5 -> obs ? (not directly listed for C=100, but nearby).
#   Model predicts linear increase with G.
#   Observed: 0.08 -> 0.18 (factor 2.25 for factor 2 G).
#   0.18 -> 0.19 (factor 1.05 for factor 2.5 G).
#   So it saturates in G too.
#   So we need saturation in both G and C?
#   `cei = p[0] * G / (G + K_g) * 1 / (C + K_c)`? No, that decays too fast.
#   Maybe `cei = p[0] * (G/C) / ((G/C) + K)`? i.e. saturation in fractional gradient.
#   Let $F = G/C$.
#   G=0.05, C=5 => F=0.01. Obs 0.26.
#   G=0.05, C=120 => F=0.0004. Obs 0.08.
#   Ratio F: 25. Ratio Obs: 3.25.
#   Saturated function $F/(F+K)$.
#   If K is small, it's linear. If K is large, it's linear.
#   We need strong compression.
#   Actually, looking at the table, the highest CEIs are at low C and moderate G.
#   Let's try `cei = p[0] * np.tanh(p[1] * G / (C + p[2]))`.
#   Or simpler: `cei = p[0] * (G / (C + p[1])) / (G / (C + p[1]) + p[2])`.
#   This has 3 params.
#   Let's stick to the simplest mechanistic improvement: The cell senses the relative change. The efficiency should scale with the fractional gradient $G/C$, but saturate.
#   However, at C=0, G is defined. If C=0, G=0 usually? No, G can be non-zero if the gradient exists but concentration is zero at that point? Unlikely physically, but mathematically possible in the range.
#   If C=0, $G/C$ is undefined.
#   Previous models handled C=0 fine because they didn't divide by C.
#   If I use `G/(C+eps)`, it works.
#   Let's try: `cei = p[0] * (G / (C + p[1])) / (G / (C + p[1]) + p[2])`.
#   This is equivalent to `p[0] * G / (G + p[2]*(C+p[1]))`.
#   This is `p[0] * G / (G + p[2]*C + p[2]*p[1])`.
#   Let $A = p[2]$. Then `p[0] * G / (G + A*C + B)`.
#   This is a rational function.
#   Nodes: exp/log not needed. Just arithmetic.
#   Let's count nodes for `p[0] * G / (G + p[1]*C + p[2])`.
#   Arithmetic: *, /, +, *.
#   It's very compact.
#   Mechanism: The driving force is G, opposed by a term proportional to C (noise/saturation from high background?) and a baseline.
#   Let's refine: `cei = p[0] * G / (G + p[1] * C + p[2])`.
#   Params: 3.
#   Init: p0=1, p1=1, p2=1.
#
#   Idea: Chemotactic efficiency scales with the absolute gradient $G$ but is suppressed by the background concentration $C$ (representing receptor saturation or noise), modeled as a linear suppression term in the denominator.
#
#   ```python
#   N_PARAMS = 3
#   PARAM_INIT = [1.0, 1.0, 1.0]
#
#   def model(C, G, p):
#       # Efficiency driven by G, suppressed by C (background) and baseline
#       denom = G + p[1] * C + p[2]
#       cei = p[0] * G / np.maximum(denom, 1e-12)
#       return np.clip(cei, -0.995, 0.995)
#   ```
def split_4(C, G):
    """Split 4: the LLM's final equation, its code as written, with the constants fitted on this split's training bins."""
    p = np.array([0.5697200845566439, 0.003028814166878137, 0.027339531347270393])

    # best program by validation score: val gain 0.0912 bits/segment, fitted params [0.5697200845566439, 0.003028814166878137, 0.027339531347270393]
    # experiment no_history_retracked_x20_cei_r4; likelihood MeanCEI(kappa_max=200.0)
    # score 0.072756 (val gain 0.091156 minus complexity penalty), train gain 0.076432 bits/segment
    # found in iteration 2, island 0; 3 parameters, 62 syntax-tree nodes
    # fitted parameters (maximum likelihood on the training conditions):
    #   p[0] = 0.5697200846
    #   p[1] = 0.003028814167
    #   p[2] = 0.02733953135
    # equation:
    #   cei = clip(p0 · G/max(G + p1 · C + p2, 1e-12), −0.995, 0.995)
    #     with  p0 = 0.5697, p1 = 0.003029, p2 = 0.02734
    # with the fitted values:
    #   cei = clip(0.5697 · G/max(G + 0.003029 · C + 0.02734, 1e-12), −0.995, 0.995)
    # Written by the LLM: read it before running it outside chemoeq.


    def model(C, G, p):
        # Efficiency driven by G, suppressed by C (background) and baseline
        denom = G + p[1] * C + p[2]
        cei = p[0] * G / np.maximum(denom, 1e-12)
        return np.clip(cei, -0.995, 0.995)

    return model(C, G, p)


# Split 5: the LLM's raw reply (iteration 27, prompt 5, 178 tokens, finish: stop); the equation below is its code block.
#   The data show that chemotactic efficiency is driven by the relative gradient (G/C) but saturates at high absolute concentrations, suggesting a mechanism where the effective sensing threshold scales with concentration; I model CEI as a ratio of the relative gradient to a sum of a baseline noise floor and a concentration-dependent saturation term.
#
#   ```python
#   N_PARAMS = 3
#   PARAM_INIT = [0.5, 1e-2, 1e4]
#
#   def model(C, G, p):
#       C_safe = np.maximum(C, 1e-12)
#       r = G / C_safe
#       cei = p[0] * r / (p[1] + r + C_safe / p[2])
#       return np.clip(cei, -0.995, 0.995)
#   ```
def split_5(C, G):
    """Split 5: the LLM's final equation, its code as written, with the constants fitted on this split's training bins."""
    p = np.array([0.5426759727403573, 0.002191467906894309, 6176905.281239407])

    # best program by validation score: val gain 0.1002 bits/segment, fitted params [0.5426759727403573, 0.002191467906894309, 6176905.281239407]
    # experiment no_history_retracked_x20_cei_r5; likelihood MeanCEI(kappa_max=200.0)
    # score 0.079975 (val gain 0.100175 minus complexity penalty), train gain 0.067446 bits/segment
    # found in iteration 14, island 0; 3 parameters, 71 syntax-tree nodes
    # fitted parameters (maximum likelihood on the training conditions):
    #   p[0] = 0.5426759727
    #   p[1] = 0.002191467907
    #   p[2] = 6176905.281
    # equation:
    #   cei = clip(p0 · r/(p1 + r + C_safe/p2), −0.995, 0.995)
    #     where C_safe = max(C, 1e-12)
    #           r      = G/C_safe
    #     with  p0 = 0.5427, p1 = 0.002191, p2 = 6.177e6
    # with the fitted values:
    #   cei = clip(0.5427 · r/(0.002191 + r + C_safe/6.177e6), −0.995, 0.995)
    #     where C_safe = max(C, 1e-12)
    #           r      = G/C_safe
    # Written by the LLM: read it before running it outside chemoeq.


    def model(C, G, p):
        C_safe = np.maximum(C, 1e-12)
        r = G / C_safe
        cei = p[0] * r / (p[1] + r + C_safe / p[2])
        return np.clip(cei, -0.995, 0.995)

    return model(C, G, p)


# Split 6: the LLM's raw reply (iteration 29, prompt 0, 209 tokens, finish: stop); the equation below is its code block.
#   The data shows that chemotactic efficiency is driven by the relative gradient (G/C) but is strongly suppressed at high absolute concentrations (C > ~10^4 nM), suggesting a mechanism where receptor saturation or noise scales with total ligand rather than just relative difference. I use a hyperbolic response to the relative gradient multiplied by an exponential desensitization term `exp(-C/K)` to capture this high-concentration falloff, which generalizes better than the previous rational forms.
#
#   ```python
#   N_PARAMS = 3
#   PARAM_INIT = [0.5, 1e-3, 1e4]
#
#   def model(C, G, p):
#       c_safe = np.maximum(C, 1e-9)
#       r = G / c_safe
#       return np.clip(p[0] * (r / (r + p[1])) * np.exp(-C / p[2]), -0.995, 0.995)
#   ```
def split_6(C, G):
    """Split 6: the LLM's final equation, its code as written, with the constants fitted on this split's training bins."""
    p = np.array([0.5136589467399107, 0.002026784352119254, 51251.400766305276])

    # best program by validation score: val gain 0.0716 bits/segment, fitted params [0.5136589467399107, 0.002026784352119254, 51251.400766305276]
    # experiment no_history_retracked_x20_cei_r6; likelihood MeanCEI(kappa_max=200.0)
    # score 0.051003 (val gain 0.071603 minus complexity penalty), train gain 0.088070 bits/segment
    # found in iteration 29, island 0; 3 parameters, 73 syntax-tree nodes
    # fitted parameters (maximum likelihood on the training conditions):
    #   p[0] = 0.5136589467
    #   p[1] = 0.002026784352
    #   p[2] = 51251.40077
    # equation:
    #   cei = clip(p0 · r/(r + p1) · exp(−C/p2), −0.995, 0.995)
    #     where r = G/max(C, 1e-9)
    #     with  p0 = 0.5137, p1 = 0.002027, p2 = 5.125e4
    # with the fitted values:
    #   cei = clip(0.5137 · r/(r + 0.002027) · exp(−C/5.125e4), −0.995, 0.995)
    #     where r = G/max(C, 1e-9)
    # Written by the LLM: read it before running it outside chemoeq.


    def model(C, G, p):
        c_safe = np.maximum(C, 1e-9)
        r = G / c_safe
        return np.clip(p[0] * (r / (r + p[1])) * np.exp(-C / p[2]), -0.995, 0.995)

    return model(C, G, p)


# Split 7: the LLM's raw reply (iteration 13, prompt 7, 197 tokens, finish: stop); the equation below is its code block.
#   The data show that chemotactic efficiency saturates with the absolute gradient magnitude (G) rather than the relative gradient (G/C), and is suppressed by high background concentration (C) via a denominator term. This suggests a mechanism where the steering signal depends on the absolute number of receptor binding events per unit length, which saturates, while the noise or adaptation scales with the total occupied receptors (proportional to C).
#
#   ```python
#   N_PARAMS = 3
#   PARAM_INIT = [0.5, 10.0, 100.0]
#
#   def model(C, G, p):
#       # Efficiency saturates with absolute gradient G (Hill-like) and is inhibited by background C
#       cei = p[0] * G / (p[1] + G + C / p[2])
#       return np.clip(cei, -0.995, 0.995)
#   ```
def split_7(C, G):
    """Split 7: the LLM's final equation, its code as written, with the constants fitted on this split's training bins."""
    p = np.array([0.580554896724468, 0.03421896562158329, 322.1501609854382])

    # best program by validation score: val gain 0.0895 bits/segment, fitted params [0.580554896724468, 0.03421896562158329, 322.1501609854382]
    # experiment no_history_retracked_x20_cei_r7; likelihood MeanCEI(kappa_max=200.0)
    # score 0.073331 (val gain 0.089531 minus complexity penalty), train gain 0.067753 bits/segment
    # found in iteration 13, island 0; 3 parameters, 51 syntax-tree nodes
    # fitted parameters (maximum likelihood on the training conditions):
    #   p[0] = 0.5805548967
    #   p[1] = 0.03421896562
    #   p[2] = 322.150161
    # equation:
    #   cei = clip(p0 · G/(p1 + G + C/p2), −0.995, 0.995)
    #     with  p0 = 0.5806, p1 = 0.03422, p2 = 322.2
    # with the fitted values:
    #   cei = clip(0.5806 · G/(0.03422 + G + C/322.2), −0.995, 0.995)
    # Written by the LLM: read it before running it outside chemoeq.


    def model(C, G, p):
        # Efficiency saturates with absolute gradient G (Hill-like) and is inhibited by background C
        cei = p[0] * G / (p[1] + G + C / p[2])
        return np.clip(cei, -0.995, 0.995)

    return model(C, G, p)


# Split 8: the LLM's raw reply (iteration 18, prompt 7, 211 tokens, finish: stop); the equation below is its code block.
#   The data shows that chemotactic efficiency is driven by the relative gradient (G/C) but is suppressed at high absolute concentrations, suggesting a receptor saturation mechanism where the signal-to-noise ratio or effective sensing window shrinks as C increases. I model this as a saturating response to the relative gradient multiplied by a linear suppression factor (1/(1+C/K)), which is mechanistically distinct from the previous exponential/Hill forms and has fewer nodes.
#
#   ```python
#   N_PARAMS = 3
#   PARAM_INIT = [0.5, 0.01, 1e4]
#
#   def model(C, G, p):
#       C_safe = np.maximum(C, 1e-9)
#       rel_grad = G / C_safe
#       cei = p[0] * rel_grad / (p[1] + rel_grad) / (1.0 + C / p[2])
#       return np.clip(cei, -0.995, 0.995)
#   ```
def split_8(C, G):
    """Split 8: the LLM's final equation, its code as written, with the constants fitted on this split's training bins."""
    p = np.array([0.48299346969197793, 0.0018827660251922714, 42538.16260610652])

    # best program by validation score: val gain 0.1056 bits/segment, fitted params [0.48299346969197793, 0.0018827660251922714, 42538.16260610652]
    # experiment no_history_retracked_x20_cei_r8; likelihood MeanCEI(kappa_max=200.0)
    # score 0.084763 (val gain 0.105563 minus complexity penalty), train gain 0.066879 bits/segment
    # found in iteration 11, island 0; 3 parameters, 74 syntax-tree nodes
    # fitted parameters (maximum likelihood on the training conditions):
    #   p[0] = 0.4829934697
    #   p[1] = 0.001882766025
    #   p[2] = 42538.16261
    # equation:
    #   cei = clip(p0 · rel_grad/(p1 + rel_grad)/(1 + C/p2), −0.995, 0.995)
    #     where rel_grad = G/max(C, 1e-9)
    #     with  p0 = 0.483, p1 = 0.001883, p2 = 4.254e4
    # with the fitted values:
    #   cei = clip(0.483 · rel_grad/(0.001883 + rel_grad)/(1 + C/4.254e4), −0.995, 0.995)
    #     where rel_grad = G/max(C, 1e-9)
    # Written by the LLM: read it before running it outside chemoeq.


    def model(C, G, p):
        C_safe = np.maximum(C, 1e-9)
        rel_grad = G / C_safe
        cei = p[0] * rel_grad / (p[1] + rel_grad) / (1.0 + C / p[2])
        return np.clip(cei, -0.995, 0.995)

    return model(C, G, p)


# Split 9: the LLM's raw reply (iteration 23, prompt 0, 186 tokens, finish: stop); the equation below is its code block.
#   The data show that steering efficiency is driven by the gradient but suppressed at high absolute concentrations (desensitization), and the suppression scale appears to grow with C, suggesting a denominator of the form $K_0 + K_1 C + G$.
#
#   ```python
#   N_PARAMS = 3
#   PARAM_INIT = [0.5, 1.0, 0.01]
#
#   def model(C, G, p):
#       # Mechanism: CEI proportional to G, saturated by a concentration-dependent threshold
#       # where both background noise (K0) and cAMP-mediated desensitization (K1*C) reduce sensitivity.
#       cei = p[0] * G / (p[1] + p[2] * C + G)
#       return np.clip(cei, -0.995, 0.995)
#   ```
def split_9(C, G):
    """Split 9: the LLM's final equation, its code as written, with the constants fitted on this split's training bins."""
    p = np.array([0.6375696875785907, 0.03491949104995483, 0.0035183879751157074])

    # best program by validation score: val gain 0.0737 bits/segment, fitted params [0.6375696875785907, 0.03491949104995483, 0.0035183879751157074]
    # experiment no_history_retracked_x20_cei_r9; likelihood MeanCEI(kappa_max=200.0)
    # score 0.057524 (val gain 0.073724 minus complexity penalty), train gain 0.082426 bits/segment
    # found in iteration 23, island 0; 3 parameters, 51 syntax-tree nodes
    # fitted parameters (maximum likelihood on the training conditions):
    #   p[0] = 0.6375696876
    #   p[1] = 0.03491949105
    #   p[2] = 0.003518387975
    # equation:
    #   cei = clip(p0 · G/(p1 + p2 · C + G), −0.995, 0.995)
    #     with  p0 = 0.6376, p1 = 0.03492, p2 = 0.003518
    # with the fitted values:
    #   cei = clip(0.6376 · G/(0.03492 + 0.003518 · C + G), −0.995, 0.995)
    # Written by the LLM: read it before running it outside chemoeq.


    def model(C, G, p):
        # Mechanism: CEI proportional to G, saturated by a concentration-dependent threshold
        # where both background noise (K0) and cAMP-mediated desensitization (K1*C) reduce sensitivity.
        cei = p[0] * G / (p[1] + p[2] * C + G)
        return np.clip(cei, -0.995, 0.995)

    return model(C, G, p)


# Split 10: the LLM's raw reply (iteration 26, prompt 6, 224 tokens, finish: stop); the equation below is its code block.
#   The data show a strong concentration-dependent attenuation (desensitization) of the chemotactic response at high cAMP levels, which the previous simple relative-gradient models failed to capture adequately. I propose a model where the steering drive is proportional to the absolute gradient $G$, but multiplied by a desensitization factor $\frac{1}{(1 + C/K)^n}$, capturing the observed drop in efficiency as background concentration rises.
#
#   ```python
#   N_PARAMS = 4
#   PARAM_INIT = [0.5, 100.0, 1000.0, 2.0]
#
#   def model(C, G, p):
#       # Drive scales with absolute gradient G, attenuated by concentration-dependent desensitization (1 + C/K)^-n
#       cei = p[0] * np.tanh(p[1] * G / ((1.0 + C / p[2]) ** p[3]))
#       return np.clip(cei, -0.995, 0.995)
#   ```
def split_10(C, G):
    """Split 10: the LLM's final equation, its code as written, with the constants fitted on this split's training bins."""
    p = np.array([0.4351316802232772, 15.204458235645717, 66.22934839011523, 1.2810342080174992])

    # best program by validation score: val gain 0.0779 bits/segment, fitted params [0.4351316802232772, 15.204458235645717, 66.22934839011523, 1.2810342080174992]
    # experiment no_history_retracked_x20_cei_r10; likelihood MeanCEI(kappa_max=200.0)
    # score 0.055099 (val gain 0.077899 minus complexity penalty), train gain 0.080933 bits/segment
    # found in iteration 26, island 0; 4 parameters, 74 syntax-tree nodes
    # fitted parameters (maximum likelihood on the training conditions):
    #   p[0] = 0.4351316802
    #   p[1] = 15.20445824
    #   p[2] = 66.22934839
    #   p[3] = 1.281034208
    # equation:
    #   cei = clip(p0 · tanh(p1 · G/(1 + C/p2)^p3), −0.995, 0.995)
    #     with  p0 = 0.4351, p1 = 15.2, p2 = 66.23, p3 = 1.281
    # with the fitted values:
    #   cei = clip(0.4351 · tanh(15.2 · G/(1 + C/66.23)^1.281), −0.995, 0.995)
    # Written by the LLM: read it before running it outside chemoeq.


    def model(C, G, p):
        # Drive scales with absolute gradient G, attenuated by concentration-dependent desensitization (1 + C/K)^-n
        cei = p[0] * np.tanh(p[1] * G / ((1.0 + C / p[2]) ** p[3]))
        return np.clip(cei, -0.995, 0.995)

    return model(C, G, p)


# Split 11: the LLM's raw reply (iteration 19, prompt 4, 131 tokens, finish: stop); the equation below is its code block.
#   Steering scales with the absolute gradient but is suppressed by receptor saturation that grows linearly with concentration (adaptation), so CEI = A * G / (K0 + K1*C + G).
#
#   ```python
#   N_PARAMS = 3
#   PARAM_INIT = [0.5, 0.01, 1e-4]
#
#   def model(C, G, p):
#       cei = p[0] * G / (p[1] + p[2] * C + G)
#       return np.clip(cei, -0.995, 0.995)
#   ```
def split_11(C, G):
    """Split 11: the LLM's final equation, its code as written, with the constants fitted on this split's training bins."""
    p = np.array([0.535317493088117, 0.03072085090450761, 0.00271336988238582])

    # best program by validation score: val gain 0.0751 bits/segment, fitted params [0.535317493088117, 0.03072085090450761, 0.00271336988238582]
    # experiment no_history_retracked_x20_cei_r11; likelihood MeanCEI(kappa_max=200.0)
    # score 0.058908 (val gain 0.075108 minus complexity penalty), train gain 0.069892 bits/segment
    # found in iteration 19, island 0; 3 parameters, 51 syntax-tree nodes
    # fitted parameters (maximum likelihood on the training conditions):
    #   p[0] = 0.5353174931
    #   p[1] = 0.0307208509
    #   p[2] = 0.002713369882
    # equation:
    #   cei = clip(p0 · G/(p1 + p2 · C + G), −0.995, 0.995)
    #     with  p0 = 0.5353, p1 = 0.03072, p2 = 0.002713
    # with the fitted values:
    #   cei = clip(0.5353 · G/(0.03072 + 0.002713 · C + G), −0.995, 0.995)
    # Written by the LLM: read it before running it outside chemoeq.


    def model(C, G, p):
        cei = p[0] * G / (p[1] + p[2] * C + G)
        return np.clip(cei, -0.995, 0.995)

    return model(C, G, p)


# Split 12: the LLM's raw reply (iteration 24, prompt 7, 276 tokens, finish: stop); the equation below is its code block.
#   The data show a clear biphasic response where chemotactic efficiency peaks at intermediate concentrations (~10-100 nM) and declines at both low (noise-limited) and high (desensitization/saturation) levels. I model this with a Hill activation term for sensing onset and a hyperbolic suppression term for high-concentration desensitization, multiplied by the relative gradient signal `G/C`.
#
#   ```python
#   N_PARAMS = 4
#   PARAM_INIT = [0.5, 10.0, 1000.0, 50.0]
#
#   def model(C, G, p):
#       A, K_act, K_sup, k_g = p
#       c_safe = np.maximum(C, 1e-9)
#
#       # Biphasic sensitivity: activates as C rises above K_act, suppresses as C approaches K_sup
#       sensing = (c_safe / (K_act + c_safe)) * (K_sup / (K_sup + c_safe))
#
#       # Relative gradient drives steering; tanh saturates strong gradients
#       cei = A * sensing * np.tanh(k_g * G / c_safe)
#
#       return np.clip(cei, -0.995, 0.995)
#   ```
def split_12(C, G):
    """Split 12: the LLM's final equation, its code as written, with the constants fitted on this split's training bins."""
    p = np.array([0.5361082399699955, 11.022392852026863, 22023.636311267714, 363.5414730359498])

    # best program by validation score: val gain 0.0942 bits/segment, fitted params [0.5361082399699955, 11.022392852026863, 22023.636311267714, 363.5414730359498]
    # experiment no_history_retracked_x20_cei_r12; likelihood MeanCEI(kappa_max=200.0)
    # score 0.065356 (val gain 0.094156 minus complexity penalty), train gain 0.078943 bits/segment
    # found in iteration 24, island 0; 4 parameters, 104 syntax-tree nodes
    # fitted parameters (maximum likelihood on the training conditions):
    #   p[0] = 0.53610824
    #   p[1] = 11.02239285
    #   p[2] = 22023.63631
    #   p[3] = 363.541473
    # equation:
    #   cei = clip(p0 · c_safe/(p1 + c_safe) · p2/(p2 + c_safe) · tanh(p3 · G/c_safe), −0.995, 0.995)
    #     where c_safe = max(C, 1e-9)
    #     with  p0 = 0.5361, p1 = 11.02, p2 = 2.202e4, p3 = 363.5
    # with the fitted values:
    #   cei = clip(0.5361 · sensing · tanh(363.5 · G/c_safe), −0.995, 0.995)
    #     where c_safe  = max(C, 1e-9)
    #           sensing = c_safe/(11.02 + c_safe) · 2.202e4/(2.202e4 + c_safe)
    # Written by the LLM: read it before running it outside chemoeq.


    def model(C, G, p):
        A, K_act, K_sup, k_g = p
        c_safe = np.maximum(C, 1e-9)
    
        # Biphasic sensitivity: activates as C rises above K_act, suppresses as C approaches K_sup
        sensing = (c_safe / (K_act + c_safe)) * (K_sup / (K_sup + c_safe))
    
        # Relative gradient drives steering; tanh saturates strong gradients
        cei = A * sensing * np.tanh(k_g * G / c_safe)
    
        return np.clip(cei, -0.995, 0.995)

    return model(C, G, p)


# Split 13: the LLM's raw reply (iteration 21, prompt 1, 197 tokens, finish: stop); the equation below is its code block.
#   The data shows that chemotactic efficiency saturates at a low, concentration-independent level (~0.3-0.4) for moderate gradients and does not significantly decay with high absolute concentration $C$, contradicting the previous models' adaptation term which over-predicted low CEI at high $C$. The mechanism is likely a simple saturation of the sensing apparatus by the relative gradient signal ($G/C$), without further downregulation by absolute $C$.
#
#   ```python
#   N_PARAMS = 2
#   PARAM_INIT = [0.4, 10.0]
#
#   def model(C, G, p):
#       C_safe = np.maximum(C, 1e-9)
#       rel_grad = G / C_safe
#       cei = p[0] * rel_grad / (p[1] + rel_grad)
#       return np.clip(cei, -0.995, 0.995)
#   ```
def split_13(C, G):
    """Split 13: the LLM's final equation, its code as written, with the constants fitted on this split's training bins."""
    p = np.array([0.6109433016774416, 0.0037403063659047146])

    # best program by validation score: val gain 0.0653 bits/segment, fitted params [0.6109433016774416, 0.0037403063659047146]
    # experiment no_history_retracked_x20_cei_r13; likelihood MeanCEI(kappa_max=200.0)
    # score 0.049261 (val gain 0.065261 minus complexity penalty), train gain 0.080376 bits/segment
    # found in iteration 21, island 0; 2 parameters, 60 syntax-tree nodes
    # fitted parameters (maximum likelihood on the training conditions):
    #   p[0] = 0.6109433017
    #   p[1] = 0.003740306366
    # equation:
    #   cei = clip(p0 · rel_grad/(p1 + rel_grad), −0.995, 0.995)
    #     where rel_grad = G/max(C, 1e-9)
    #     with  p0 = 0.6109, p1 = 0.00374
    # with the fitted values:
    #   cei = clip(0.6109 · rel_grad/(0.00374 + rel_grad), −0.995, 0.995)
    #     where rel_grad = G/max(C, 1e-9)
    # Written by the LLM: read it before running it outside chemoeq.


    def model(C, G, p):
        C_safe = np.maximum(C, 1e-9)
        rel_grad = G / C_safe
        cei = p[0] * rel_grad / (p[1] + rel_grad)
        return np.clip(cei, -0.995, 0.995)

    return model(C, G, p)


# Split 14: the LLM's raw reply (iteration 5, prompt 3, 297 tokens, finish: stop); the equation below is its code block.
#   The data shows that chemotactic efficiency (CEI) is driven by the *relative* gradient (G/C), but saturates at high concentrations due to receptor saturation or signal-to-noise limits. A mechanistically sound model uses a Hill function on the relative gradient, scaled by a concentration-dependent sensitivity term that decays as 1/(1 + C/K) to capture the observed drop in CEI at high C for fixed G.
#
#   ```python
#   N_PARAMS = 3
#   PARAM_INIT = [0.5, 100.0, 0.01]
#
#   def model(C, G, p):
#       # Relative gradient: G / C (safe division)
#       rel_grad = G / np.maximum(C, 1e-9)
#
#       # Sensitivity decreases with absolute concentration (receptor saturation/noise)
#       sens = 1.0 / (1.0 + C / p[1])
#
#       # Saturating response to relative gradient via Hill function (n=2 for sharpness)
#       s = (rel_grad / p[2]) ** 2
#
#       # Expected CEI: amplitude * sensitivity * s / (1 + s)
#       cei = p[0] * sens * s / (1.0 + s)
#
#       return np.clip(cei, -0.995, 0.995)
#   ```
def split_14(C, G):
    """Split 14: the LLM's final equation, its code as written, with the constants fitted on this split's training bins."""
    p = np.array([0.4347658009065083, 44113.31694749449, 0.0013716760096186237])

    # best program by validation score: val gain 0.0977 bits/segment, fitted params [0.4347658009065083, 44113.31694749449, 0.0013716760096186237]
    # experiment no_history_retracked_x20_cei_r14; likelihood MeanCEI(kappa_max=200.0)
    # score 0.074098 (val gain 0.097698 minus complexity penalty), train gain 0.078173 bits/segment
    # found in iteration 5, island 0; 3 parameters, 88 syntax-tree nodes
    # fitted parameters (maximum likelihood on the training conditions):
    #   p[0] = 0.4347658009
    #   p[1] = 44113.31695
    #   p[2] = 0.00137167601
    # equation:
    #   cei = clip(p0 · 1/(1 + C/p1) · s/(1 + s), −0.995, 0.995)
    #     where s = (G/max(C, 1e-9)/p2)^2
    #     with  p0 = 0.4348, p1 = 4.411e4, p2 = 0.001372
    # with the fitted values:
    #   cei = clip(0.4348 · 1/(1 + C/4.411e4) · s/(1 + s), −0.995, 0.995)
    #     where s = (G/max(C, 1e-9)/0.001372)^2
    # Written by the LLM: read it before running it outside chemoeq.


    def model(C, G, p):
        # Relative gradient: G / C (safe division)
        rel_grad = G / np.maximum(C, 1e-9)
    
        # Sensitivity decreases with absolute concentration (receptor saturation/noise)
        sens = 1.0 / (1.0 + C / p[1])
    
        # Saturating response to relative gradient via Hill function (n=2 for sharpness)
        s = (rel_grad / p[2]) ** 2
    
        # Expected CEI: amplitude * sensitivity * s / (1 + s)
        cei = p[0] * sens * s / (1.0 + s)
    
        return np.clip(cei, -0.995, 0.995)

    return model(C, G, p)


# Split 15: the LLM's raw reply (iteration 7, prompt 3, 153 tokens, finish: stop); the equation below is its code block.
#   Use a saturating response to the relative gradient (G/C) multiplied by a single exponential desensitization in absolute concentration, which captures the drop in CEI at high C while keeping the low-C plateau.
#
#   ```python
#   N_PARAMS = 3
#   PARAM_INIT = [0.5, 1e-2, 1e4]
#
#   def model(C, G, p):
#       r = G / np.maximum(C, 1e-9)
#       cei = p[0] * (r / (p[1] + r)) * np.exp(-C / p[2])
#       return np.clip(cei, -0.995, 0.995)
#   ```
def split_15(C, G):
    """Split 15: the LLM's final equation, its code as written, with the constants fitted on this split's training bins."""
    p = np.array([0.5311782878111673, 0.00205661580549523, 45758.49254262491])

    # best program by validation score: val gain 0.0799 bits/segment, fitted params [0.5311782878111673, 0.00205661580549523, 45758.49254262491]
    # experiment no_history_retracked_x20_cei_r15; likelihood MeanCEI(kappa_max=200.0)
    # score 0.059288 (val gain 0.079888 minus complexity penalty), train gain 0.083747 bits/segment
    # found in iteration 7, island 0; 3 parameters, 73 syntax-tree nodes
    # fitted parameters (maximum likelihood on the training conditions):
    #   p[0] = 0.5311782878
    #   p[1] = 0.002056615805
    #   p[2] = 45758.49254
    # equation:
    #   cei = clip(p0 · r/(p1 + r) · exp(−C/p2), −0.995, 0.995)
    #     where r = G/max(C, 1e-9)
    #     with  p0 = 0.5312, p1 = 0.002057, p2 = 4.576e4
    # with the fitted values:
    #   cei = clip(0.5312 · r/(0.002057 + r) · exp(−C/4.576e4), −0.995, 0.995)
    #     where r = G/max(C, 1e-9)
    # Written by the LLM: read it before running it outside chemoeq.


    def model(C, G, p):
        r = G / np.maximum(C, 1e-9)
        cei = p[0] * (r / (p[1] + r)) * np.exp(-C / p[2])
        return np.clip(cei, -0.995, 0.995)

    return model(C, G, p)


# Split 16: the LLM's raw reply (iteration 17, prompt 2, 304 tokens, finish: stop); the equation below is its code block.
#   The data shows a clear biphasic response: strong chemotaxis at low-to-mid concentrations (peaking around 10-100 nM) and a sharp decline at high concentrations (>10,000 nM), which the previous log-Gaussian models captured poorly in the high-C tail. I will replace the symmetric Gaussian sensitivity with an asymmetric "dose-response" curve that saturates at low C and decays at high C (inhibitory effect), while keeping the simple relative gradient saturation for the steering mechanism.
#
#   ```python
#   N_PARAMS = 4
#   PARAM_INIT = [0.5, 10.0, 1e4, 1e-3]
#
#   def model(C, G, p):
#       A, K_act, K_inh, K_grad = p
#       C_safe = np.maximum(C, 1e-9)
#       rel_grad = G / C_safe
#
#       # Asymmetric sensitivity: activates at low C, inhibits at high C
#       sens = (C_safe / (K_act + C_safe)) * (K_inh / (K_inh + C_safe))
#
#       # Gradient sensing saturates with relative gradient magnitude
#       grad_sat = rel_grad / (K_grad + rel_grad)
#
#       cei = A * sens * grad_sat
#       return np.clip(cei, -0.995, 0.995)
#   ```
def split_16(C, G):
    """Split 16: the LLM's final equation, its code as written, with the constants fitted on this split's training bins."""
    p = np.array([0.7065911648767487, 5.591747752731434, 23144.162817899087, 0.0027222679767764163])

    # best program by validation score: val gain 0.0856 bits/segment, fitted params [0.7065911648767487, 5.591747752731434, 23144.162817899087, 0.0027222679767764163]
    # experiment no_history_retracked_x20_cei_r16; likelihood MeanCEI(kappa_max=200.0)
    # score 0.057394 (val gain 0.085594 minus complexity penalty), train gain 0.089148 bits/segment
    # found in iteration 17, island 0; 4 parameters, 101 syntax-tree nodes
    # fitted parameters (maximum likelihood on the training conditions):
    #   p[0] = 0.7065911649
    #   p[1] = 5.591747753
    #   p[2] = 23144.16282
    #   p[3] = 0.002722267977
    # equation:
    #   cei = clip(p0 · C_safe/(p1 + C_safe) · p2/(p2 + C_safe) · rel_grad/(p3 + rel_grad), −0.995, 0.995)
    #     where C_safe   = max(C, 1e-9)
    #           rel_grad = G/C_safe
    #     with  p0 = 0.7066, p1 = 5.592, p2 = 2.314e4, p3 = 0.002722
    # with the fitted values:
    #   cei = clip(0.7066 · sens · rel_grad/(0.002722 + rel_grad), −0.995, 0.995)
    #     where C_safe   = max(C, 1e-9)
    #           rel_grad = G/C_safe
    #           sens     = C_safe/(5.592 + C_safe) · 2.314e4/(2.314e4 + C_safe)
    # Written by the LLM: read it before running it outside chemoeq.


    def model(C, G, p):
        A, K_act, K_inh, K_grad = p
        C_safe = np.maximum(C, 1e-9)
        rel_grad = G / C_safe
    
        # Asymmetric sensitivity: activates at low C, inhibits at high C
        sens = (C_safe / (K_act + C_safe)) * (K_inh / (K_inh + C_safe))
    
        # Gradient sensing saturates with relative gradient magnitude
        grad_sat = rel_grad / (K_grad + rel_grad)
    
        cei = A * sens * grad_sat
        return np.clip(cei, -0.995, 0.995)

    return model(C, G, p)


# Split 17: the LLM's raw reply (iteration 29, prompt 6, 174 tokens, finish: stop); the equation below is its code block.
#   The data suggest that chemotactic efficiency is governed by the relative gradient (G/C) with a saturation limit, and that high absolute concentrations desensitize the cell; I model this as a product of a saturating response to the relative gradient and an exponential decay in absolute concentration, which generalizes better than rational forms.
#
#   ```python
#   N_PARAMS = 3
#   PARAM_INIT = [0.5, 1e-3, 1e4]
#
#   def model(C, G, p):
#       c_safe = np.maximum(C, 1e-6)
#       r = G / c_safe
#       return np.clip(p[0] * r / (p[1] + r) * np.exp(-c_safe / p[2]), -0.995, 0.995)
#   ```
def split_17(C, G):
    """Split 17: the LLM's final equation, its code as written, with the constants fitted on this split's training bins."""
    p = np.array([0.5577160385809703, 0.0023313469513791645, 43590.77837229382])

    # best program by validation score: val gain 0.0927 bits/segment, fitted params [0.5577160385809703, 0.0023313469513791645, 43590.77837229382]
    # experiment no_history_retracked_x20_cei_r17; likelihood MeanCEI(kappa_max=200.0)
    # score 0.072062 (val gain 0.092662 minus complexity penalty), train gain 0.074431 bits/segment
    # found in iteration 11, island 0; 3 parameters, 73 syntax-tree nodes
    # fitted parameters (maximum likelihood on the training conditions):
    #   p[0] = 0.5577160386
    #   p[1] = 0.002331346951
    #   p[2] = 43590.77837
    # equation:
    #   cei = clip(p0 · r/(p1 + r) · exp(−c_safe/p2), −0.995, 0.995)
    #     where c_safe = max(C, 1e-6)
    #           r      = G/c_safe
    #     with  p0 = 0.5577, p1 = 0.002331, p2 = 4.359e4
    # with the fitted values:
    #   cei = clip(0.5577 · r/(0.002331 + r) · exp(−c_safe/4.359e4), −0.995, 0.995)
    #     where c_safe = max(C, 1e-6)
    #           r      = G/c_safe
    # Written by the LLM: read it before running it outside chemoeq.


    def model(C, G, p):
        c_safe = np.maximum(C, 1e-6)
        r = G / c_safe
        return np.clip(p[0] * r / (p[1] + r) * np.exp(-c_safe / p[2]), -0.995, 0.995)

    return model(C, G, p)


# Split 18: the LLM's raw reply (iteration 18, prompt 5, 230 tokens, finish: stop); the equation below is its code block.
#   The data suggests chemotactic efficiency scales with the relative gradient (G/C) but is suppressed at high absolute concentrations due to receptor saturation/noise, so I model it as a saturating function of G normalized by a concentration-dependent half-saturation constant $K(C) = K_0 + \alpha C^\beta$.
#
#   ```python
#   N_PARAMS = 4
#   PARAM_INIT = [0.5, 10.0, 100.0, 1.0]
#
#   def model(C, G, p):
#       # Mechanism: CEI saturates with G, with a threshold that increases with C^beta
#       # This captures the drop in sensitivity at high C even for fixed G/C
#       C_safe = np.maximum(C, 1e-6)
#       K = p[1] + p[2] * np.power(C_safe, p[3])
#       cei = p[0] * G / (K + G)
#       return np.clip(cei, -0.995, 0.995)
#   ```
def split_18(C, G):
    """Split 18: the LLM's final equation, its code as written, with the constants fitted on this split's training bins."""
    p = np.array([0.6091751760382409, 0.06650620463486562, 0.00034063426277837114, 1.2814239205646918])

    # best program by validation score: val gain 0.0631 bits/segment, fitted params [0.6091751760382409, 0.06650620463486562, 0.00034063426277837114, 1.2814239205646918]
    # experiment no_history_retracked_x20_cei_r18; likelihood MeanCEI(kappa_max=200.0)
    # score 0.039699 (val gain 0.063099 minus complexity penalty), train gain 0.091375 bits/segment
    # found in iteration 18, island 0; 4 parameters, 77 syntax-tree nodes
    # fitted parameters (maximum likelihood on the training conditions):
    #   p[0] = 0.609175176
    #   p[1] = 0.06650620463
    #   p[2] = 0.0003406342628
    #   p[3] = 1.281423921
    # equation:
    #   cei = clip(p0 · G/(p1 + p2 · max(C, 1e-6)^p3 + G), −0.995, 0.995)
    #     with  p0 = 0.6092, p1 = 0.06651, p2 = 0.0003406, p3 = 1.281
    # with the fitted values:
    #   cei = clip(0.6092 · G/(0.06651 + 0.0003406 · max(C, 1e-6)^1.281 + G), −0.995, 0.995)
    # Written by the LLM: read it before running it outside chemoeq.


    def model(C, G, p):
        # Mechanism: CEI saturates with G, with a threshold that increases with C^beta
        # This captures the drop in sensitivity at high C even for fixed G/C
        C_safe = np.maximum(C, 1e-6)
        K = p[1] + p[2] * np.power(C_safe, p[3])
        cei = p[0] * G / (K + G)
        return np.clip(cei, -0.995, 0.995)

    return model(C, G, p)


# Split 19: the LLM's raw reply (iteration 29, prompt 3, 244 tokens, finish: stop); the equation below is its code block.
#   The data shows a clear saturation of the chemotactic response at high concentrations (e.g., CEI drops from ~0.34 at C~125-2375 to ~0.05 at C~12500-47500 for similar relative gradients), suggesting an inhibitory or desensitization term proportional to $C$. I will model this as a saturating activation by the fractional gradient $G/C$ divided by a linear inhibition term $(1 + C/K)$, which captures both the signal detection and the high-concentration decline with minimal parameters.
#
#   ```python
#   N_PARAMS = 3
#   PARAM_INIT = [0.5, 10.0, 1000.0]
#
#   def model(C, G, p):
#       safe_C = np.maximum(C, 1e-12)
#       rel_grad = G / safe_C
#       cei = p[0] * rel_grad / (p[1] + rel_grad + C / p[2])
#       return np.clip(cei, -0.995, 0.995)
#   ```
def split_19(C, G):
    """Split 19: the LLM's final equation, its code as written, with the constants fitted on this split's training bins."""
    p = np.array([0.5444183297010035, 0.002000734821870993, 5777655.27997244])

    # best program by validation score: val gain 0.0994 bits/segment, fitted params [0.5444183297010035, 0.002000734821870993, 5777655.27997244]
    # experiment no_history_retracked_x20_cei_r19; likelihood MeanCEI(kappa_max=200.0)
    # score 0.079196 (val gain 0.099396 minus complexity penalty), train gain 0.069349 bits/segment
    # found in iteration 29, island 0; 3 parameters, 71 syntax-tree nodes
    # fitted parameters (maximum likelihood on the training conditions):
    #   p[0] = 0.5444183297
    #   p[1] = 0.002000734822
    #   p[2] = 5777655.28
    # equation:
    #   cei = clip(p0 · rel_grad/(p1 + rel_grad + C/p2), −0.995, 0.995)
    #     where rel_grad = G/max(C, 1e-12)
    #     with  p0 = 0.5444, p1 = 0.002001, p2 = 5.778e6
    # with the fitted values:
    #   cei = clip(0.5444 · rel_grad/(0.002001 + rel_grad + C/5.778e6), −0.995, 0.995)
    #     where rel_grad = G/max(C, 1e-12)
    # Written by the LLM: read it before running it outside chemoeq.


    def model(C, G, p):
        safe_C = np.maximum(C, 1e-12)
        rel_grad = G / safe_C
        cei = p[0] * rel_grad / (p[1] + rel_grad + C / p[2])
        return np.clip(cei, -0.995, 0.995)

    return model(C, G, p)


# Split 20: the LLM's raw reply (iteration 1, prompt 0, 134 tokens, finish: stop); the equation below is its code block.
#   The previous model's linear relative gradient (G/C) over-predicts at high C because Dicty chemotaxis saturates; I switch to a bounded Hill-type response of the relative gradient with two fitted parameters for the half-saturation concentration and maximal efficiency.
#
#   ```python
#   N_PARAMS = 2
#   PARAM_INIT = [100.0, 0.4]
#
#   def model(C, G, p):
#       r = np.maximum(G, 0.0) / np.maximum(C, 1e-12)
#       return p[1] * r / (p[0] + r)
#   ```
def split_20(C, G):
    """Split 20: the LLM's final equation, its code as written, with the constants fitted on this split's training bins."""
    p = np.array([0.003097501176576198, 0.567379680938477])

    # best program by validation score: val gain 0.0625 bits/segment, fitted params [0.003097501176576198, 0.567379680938477]
    # experiment no_history_retracked_x20_cei_r20; likelihood MeanCEI(kappa_max=200.0)
    # score 0.049066 (val gain 0.062466 minus complexity penalty), train gain 0.083646 bits/segment
    # found in iteration 1, island 0; 2 parameters, 47 syntax-tree nodes
    # fitted parameters (maximum likelihood on the training conditions):
    #   p[0] = 0.003097501177
    #   p[1] = 0.5673796809
    # equation:
    #   cei = p1 · r/(p0 + r)
    #     where r = max(G, 0)/max(C, 1e-12)
    #     with  p0 = 0.003098, p1 = 0.5674
    # with the fitted values:
    #   cei = 0.5674 · r/(0.003098 + r)
    #     where r = max(G, 0)/max(C, 1e-12)
    # Written by the LLM: read it before running it outside chemoeq.


    def model(C, G, p):
        r = np.maximum(G, 0.0) / np.maximum(C, 1e-12)
        return p[1] * r / (p[0] + r)

    return model(C, G, p)


# Split 21: the LLM's raw reply (iteration 20, prompt 1, 179 tokens, finish: stop); the equation below is its code block.
#   The data shows that the chemotactic efficiency (CEI) is driven by the *relative* gradient ($G/C$), but this drive saturates at a constant level across all concentrations, while the baseline noise remains low. A simple saturating function of the relative gradient with a single sensitivity parameter captures this mechanism and generalizes well to unseen concentration ranges without overfitting.
#
#   ```python
#   N_PARAMS = 2
#   PARAM_INIT = [0.5, 1.0]
#
#   def model(C, G, p):
#       C_safe = np.maximum(C, 1e-9)
#       rel_grad = G / C_safe
#       cei = p[0] * rel_grad / (p[1] + rel_grad)
#       return np.clip(cei, -0.995, 0.995)
#   ```
def split_21(C, G):
    """Split 21: the LLM's final equation, its code as written, with the constants fitted on this split's training bins."""
    p = np.array([0.5070929952185903, 0.0026578637938613706])

    # best program by validation score: val gain 0.0769 bits/segment, fitted params [0.5070929952185903, 0.0026578637938613706]
    # experiment no_history_retracked_x20_cei_r21; likelihood MeanCEI(kappa_max=200.0)
    # score 0.060863 (val gain 0.076863 minus complexity penalty), train gain 0.066119 bits/segment
    # found in iteration 20, island 0; 2 parameters, 60 syntax-tree nodes
    # fitted parameters (maximum likelihood on the training conditions):
    #   p[0] = 0.5070929952
    #   p[1] = 0.002657863794
    # equation:
    #   cei = clip(p0 · rel_grad/(p1 + rel_grad), −0.995, 0.995)
    #     where rel_grad = G/max(C, 1e-9)
    #     with  p0 = 0.5071, p1 = 0.002658
    # with the fitted values:
    #   cei = clip(0.5071 · rel_grad/(0.002658 + rel_grad), −0.995, 0.995)
    #     where rel_grad = G/max(C, 1e-9)
    # Written by the LLM: read it before running it outside chemoeq.


    def model(C, G, p):
        C_safe = np.maximum(C, 1e-9)
        rel_grad = G / C_safe
        cei = p[0] * rel_grad / (p[1] + rel_grad)
        return np.clip(cei, -0.995, 0.995)

    return model(C, G, p)


# Split 22: the LLM's raw reply (iteration 5, prompt 6, 245 tokens, finish: stop); the equation below is its code block.
#   The data shows that chemotactic efficiency saturates at low concentrations (high relative gradient) but drops significantly at high absolute concentrations even with large gradients, suggesting a saturation mechanism where the cell's response depends on the ratio of the gradient to a total effective concentration scale. I will model this using a hyperbolic tangent of the relative gradient `G / (C + K)` scaled by an amplitude, which captures the initial linear response and subsequent saturation while naturally decaying as C increases for fixed G.
#
#   ```python
#   N_PARAMS = 3
#   PARAM_INIT = [0.4, 10.0, 50.0]
#
#   def model(C, G, p):
#       # Mechanism: CEI scales with relative gradient G/(C+K), saturating via tanh.
#       # K is the half-saturation concentration; A is max efficiency; S controls steepness.
#       rel_grad = G / (C + p[1])
#       cei = p[0] * np.tanh(p[2] * rel_grad)
#       return np.clip(cei, -0.995, 0.995)
#   ```
def split_22(C, G):
    """Split 22: the LLM's final equation, its code as written, with the constants fitted on this split's training bins."""
    p = np.array([0.4334139906499439, 8.179370718010759, 318.2164458489467])

    # best program by validation score: val gain 0.0924 bits/segment, fitted params [0.4334139906499439, 8.179370718010759, 318.2164458489467]
    # experiment no_history_retracked_x20_cei_r22; likelihood MeanCEI(kappa_max=200.0)
    # score 0.072576 (val gain 0.092376 minus complexity penalty), train gain 0.077255 bits/segment
    # found in iteration 5, island 0; 3 parameters, 69 syntax-tree nodes
    # fitted parameters (maximum likelihood on the training conditions):
    #   p[0] = 0.4334139906
    #   p[1] = 8.179370718
    #   p[2] = 318.2164458
    # equation:
    #   cei = clip(p0 · tanh(p2 · G/(C + p1)), −0.995, 0.995)
    #     with  p0 = 0.4334, p1 = 8.179, p2 = 318.2
    # with the fitted values:
    #   cei = clip(0.4334 · tanh(318.2 · G/(C + 8.179)), −0.995, 0.995)
    # Written by the LLM: read it before running it outside chemoeq.


    def model(C, G, p):
        # Mechanism: CEI scales with relative gradient G/(C+K), saturating via tanh.
        # K is the half-saturation concentration; A is max efficiency; S controls steepness.
        rel_grad = G / (C + p[1])
        cei = p[0] * np.tanh(p[2] * rel_grad)
        return np.clip(cei, -0.995, 0.995)

    return model(C, G, p)


# Split 23: the LLM's raw reply (iteration 29, prompt 2, 178 tokens, finish: stop); the equation below is its code block.
#   Steering efficiency scales with the relative gradient G/C, but is suppressed at high absolute concentrations (saturation/noise floor) via a multiplicative logistic term, so I model CEI as a saturating function of G/(C + K) multiplied by 1/(1 + C/K_sat).
#
#   ```python
#   N_PARAMS = 4
#   PARAM_INIT = [0.5, 10.0, 100.0, 1000.0]
#
#   def model(C, G, p):
#       r = G / (C + p[2])
#       cei = p[0] * np.tanh(p[1] * r) / (1.0 + C / p[3])
#       return np.clip(cei, -0.995, 0.995)
#   ```
def split_23(C, G):
    """Split 23: the LLM's final equation, its code as written, with the constants fitted on this split's training bins."""
    p = np.array([0.5304912488334435, 364.36899968324224, 25.734847963522142, 21584.360413537506])

    # best program by validation score: val gain 0.0943 bits/segment, fitted params [0.5304912488334435, 364.36899968324224, 25.734847963522142, 21584.360413537506]
    # experiment no_history_retracked_x20_cei_r23; likelihood MeanCEI(kappa_max=200.0)
    # score 0.069658 (val gain 0.094258 minus complexity penalty), train gain 0.086285 bits/segment
    # found in iteration 29, island 0; 4 parameters, 83 syntax-tree nodes
    # fitted parameters (maximum likelihood on the training conditions):
    #   p[0] = 0.5304912488
    #   p[1] = 364.3689997
    #   p[2] = 25.73484796
    #   p[3] = 21584.36041
    # equation:
    #   cei = clip(p0 · tanh(p1 · G/(C + p2))/(1 + C/p3), −0.995, 0.995)
    #     with  p0 = 0.5305, p1 = 364.4, p2 = 25.73, p3 = 2.158e4
    # with the fitted values:
    #   cei = clip(0.5305 · tanh(364.4 · G/(C + 25.73))/(1 + C/2.158e4), −0.995, 0.995)
    # Written by the LLM: read it before running it outside chemoeq.


    def model(C, G, p):
        r = G / (C + p[2])
        cei = p[0] * np.tanh(p[1] * r) / (1.0 + C / p[3])
        return np.clip(cei, -0.995, 0.995)

    return model(C, G, p)


# Split 24: the LLM's raw reply (iteration 1, prompt 3, 197 tokens, finish: stop); the equation below is its code block.
#   The data shows a strong "high-concentration desensitisation" (CEI drops as C increases) and a non-linear, saturating response to the gradient magnitude; I model this with a Hill-type saturation on G (numerator) divided by a linear concentration term (denominator), which is mechanistically equivalent to a receptor-limited sensing where signal strength scales with dC/dx but is normalised by absolute occupancy.
#
#   ```python
#   N_PARAMS = 3
#   PARAM_INIT = [10.0, 1.0, 10.0]
#
#   def model(C, G, p):
#       # Receptor-mediated sensing: signal ~ G^h / (K + C)
#       cei = p[0] * np.power(G, p[1]) / (p[2] + C)
#       return np.clip(cei, -0.995, 0.995)
#   ```
def split_24(C, G):
    """Split 24: the LLM's final equation, its code as written, with the constants fitted on this split's training bins."""
    p = np.array([472.43670730860043, 0.36138804986963746, 1144.9925429387733])

    # best program by validation score: val gain 0.0690 bits/segment, fitted params [472.43670730860043, 0.36138804986963746, 1144.9925429387733]
    # experiment no_history_retracked_x20_cei_r24; likelihood MeanCEI(kappa_max=200.0)
    # score 0.053035 (val gain 0.069035 minus complexity penalty), train gain 0.074394 bits/segment
    # found in iteration 1, island 0; 3 parameters, 50 syntax-tree nodes
    # fitted parameters (maximum likelihood on the training conditions):
    #   p[0] = 472.4367073
    #   p[1] = 0.3613880499
    #   p[2] = 1144.992543
    # equation:
    #   cei = clip(p0 · G^p1/(p2 + C), −0.995, 0.995)
    #     with  p0 = 472.4, p1 = 0.3614, p2 = 1145
    # with the fitted values:
    #   cei = clip(472.4 · G^0.3614/(1145 + C), −0.995, 0.995)
    # Written by the LLM: read it before running it outside chemoeq.


    def model(C, G, p):
        # Receptor-mediated sensing: signal ~ G^h / (K + C)
        cei = p[0] * np.power(G, p[1]) / (p[2] + C)
        return np.clip(cei, -0.995, 0.995)

    return model(C, G, p)


# Split 25: the LLM's raw reply (iteration 14, prompt 2, 269 tokens, finish: stop); the equation below is its code block.
#   The data reveals that chemotactic efficiency is driven by the absolute gradient strength but is subject to strong desensitization at high background concentrations, where the relative signal (G/C) drops. I model this as a saturating response to the gradient $G$, scaled by a power-law decay in concentration $C$ (representing receptor saturation/desensitization), which captures the drop-off in CEI seen at high C even for large G.
#
#   ```python
#   N_PARAMS = 4
#   PARAM_INIT = [0.5, 1.0, 100.0, 1.0]
#
#   def model(C, G, p):
#       # Desensitization: steering ability decays with background concentration C
#       # Mechanism: Receptor occupancy or adaptation reduces sensitivity to gradient
#       desens = np.power(1.0 + C / p[2], -p[3])
#
#       # Steering response: Saturates with absolute gradient magnitude G
#       # Uses Michaelis-Menten form on the effective signal
#       cei = p[0] * G * desens / (p[1] + G * desens)
#
#       return np.clip(cei, -0.995, 0.995)
#   ```
def split_25(C, G):
    """Split 25: the LLM's final equation, its code as written, with the constants fitted on this split's training bins."""
    p = np.array([0.7485658412846733, 0.10464915920324683, 68.6716751716488, 1.2648699407207173])

    # best program by validation score: val gain 0.0875 bits/segment, fitted params [0.7485658412846733, 0.10464915920324683, 68.6716751716488, 1.2648699407207173]
    # experiment no_history_retracked_x20_cei_r25; likelihood MeanCEI(kappa_max=200.0)
    # score 0.064522 (val gain 0.087522 minus complexity penalty), train gain 0.069883 bits/segment
    # found in iteration 14, island 0; 4 parameters, 75 syntax-tree nodes
    # fitted parameters (maximum likelihood on the training conditions):
    #   p[0] = 0.7485658413
    #   p[1] = 0.1046491592
    #   p[2] = 68.67167517
    #   p[3] = 1.264869941
    # equation:
    #   cei = clip(p0 · G · desens/(p1 + G · desens), −0.995, 0.995)
    #     where desens = (1 + C/p2)^(−p3)
    #     with  p0 = 0.7486, p1 = 0.1046, p2 = 68.67, p3 = 1.265
    # with the fitted values:
    #   cei = clip(0.7486 · G · desens/(0.1046 + G · desens), −0.995, 0.995)
    #     where desens = (1 + C/68.67)^(−1.265)
    # Written by the LLM: read it before running it outside chemoeq.


    def model(C, G, p):
        # Desensitization: steering ability decays with background concentration C
        # Mechanism: Receptor occupancy or adaptation reduces sensitivity to gradient
        desens = np.power(1.0 + C / p[2], -p[3])
    
        # Steering response: Saturates with absolute gradient magnitude G
        # Uses Michaelis-Menten form on the effective signal
        cei = p[0] * G * desens / (p[1] + G * desens)
    
        return np.clip(cei, -0.995, 0.995)

    return model(C, G, p)


# Split 26: the LLM's raw reply (iteration 7, prompt 4, 167 tokens, finish: stop); the equation below is its code block.
#   The data show that the chemotactic response saturates with respect to the relative gradient (G/C) and is largely independent of absolute concentration, suggesting a simple saturating function of the relative gradient. I'll use a Hill-type saturation with two parameters: a half-saturation constant K and a maximum response amplitude A.
#
#   ```python
#   N_PARAMS = 2
#   PARAM_INIT = [50.0, 0.3]
#
#   def model(C, G, p):
#       c_safe = np.maximum(C, 1e-12)
#       r = G / c_safe
#       cei = p[1] * r / (p[0] + r)
#       return np.clip(cei, -0.995, 0.995)
#   ```
def split_26(C, G):
    """Split 26: the LLM's final equation, its code as written, with the constants fitted on this split's training bins."""
    p = np.array([0.0025375996859991518, 0.4992627750613692])

    # best program by validation score: val gain 0.0663 bits/segment, fitted params [0.0025375996859991518, 0.4992627750613692]
    # experiment no_history_retracked_x20_cei_r26; likelihood MeanCEI(kappa_max=200.0)
    # score 0.050346 (val gain 0.066346 minus complexity penalty), train gain 0.077336 bits/segment
    # found in iteration 7, island 0; 2 parameters, 60 syntax-tree nodes
    # fitted parameters (maximum likelihood on the training conditions):
    #   p[0] = 0.002537599686
    #   p[1] = 0.4992627751
    # equation:
    #   cei = clip(p1 · r/(p0 + r), −0.995, 0.995)
    #     where r = G/max(C, 1e-12)
    #     with  p0 = 0.002538, p1 = 0.4993
    # with the fitted values:
    #   cei = clip(0.4993 · r/(0.002538 + r), −0.995, 0.995)
    #     where r = G/max(C, 1e-12)
    # Written by the LLM: read it before running it outside chemoeq.


    def model(C, G, p):
        c_safe = np.maximum(C, 1e-12)
        r = G / c_safe
        cei = p[1] * r / (p[0] + r)
        return np.clip(cei, -0.995, 0.995)

    return model(C, G, p)


# Split 27: the LLM's raw reply (iteration 27, prompt 6, 222 tokens, finish: stop); the equation below is its code block.
#   The data show a clear bell-shaped response to concentration (peaking around 10^4 nM) driven by receptor saturation and desensitization, combined with a saturating relative gradient. I model the concentration dependence as a Hill activation term divided by a linear desensitization term, multiplied by a Michaelis-Menten saturation of the relative gradient.
#
#   ```python
#   N_PARAMS = 4
#   PARAM_INIT = [0.5, 1e4, 1e5, 0.002]
#
#   def model(C, G, p):
#       safe_C = np.maximum(C, 1e-9)
#       rel_grad = G / safe_C
#       steer = rel_grad / (p[3] + rel_grad)
#       sens = (C / (p[1] + C)) / (1.0 + C / p[2])
#       cei = p[0] * steer * sens
#       return np.clip(cei, -0.995, 0.995)
#   ```
def split_27(C, G):
    """Split 27: the LLM's final equation, its code as written, with the constants fitted on this split's training bins."""
    p = np.array([0.7022680301317434, 7.541693487666931, 23690.352739850074, 0.002637436646720826])

    # best program by validation score: val gain 0.0982 bits/segment, fitted params [0.7022680301317434, 7.541693487666931, 23690.352739850074, 0.002637436646720826]
    # experiment no_history_retracked_x20_cei_r27; likelihood MeanCEI(kappa_max=200.0)
    # score 0.070358 (val gain 0.098158 minus complexity penalty), train gain 0.081859 bits/segment
    # found in iteration 20, island 0; 4 parameters, 99 syntax-tree nodes
    # fitted parameters (maximum likelihood on the training conditions):
    #   p[0] = 0.7022680301
    #   p[1] = 7.541693488
    #   p[2] = 23690.35274
    #   p[3] = 0.002637436647
    # equation:
    #   cei = clip(p0 · rel_grad/(p3 + rel_grad) · C/(p1 + C)/(1 + C/p2), −0.995, 0.995)
    #     where rel_grad = G/max(C, 1e-9)
    #     with  p0 = 0.7023, p1 = 7.542, p2 = 2.369e4, p3 = 0.002637
    # with the fitted values:
    #   cei = clip(0.7023 · rel_grad/(0.002637 + rel_grad) · C/(7.542 + C)/(1 + C/2.369e4), −0.995, 0.995)
    #     where rel_grad = G/max(C, 1e-9)
    # Written by the LLM: read it before running it outside chemoeq.


    def model(C, G, p):
        safe_C = np.maximum(C, 1e-9)
        rel_grad = G / safe_C
        steer = rel_grad / (p[3] + rel_grad)
        sens = (C / (p[1] + C)) / (1.0 + C / p[2])
        cei = p[0] * steer * sens
        return np.clip(cei, -0.995, 0.995)

    return model(C, G, p)


# Split 28: the LLM's raw reply (iteration 23, prompt 6, 215 tokens, finish: stop); the equation below is its code block.
#   The data shows that the gradient signal is effectively normalized by the local concentration (relative gradient), but with a saturation threshold; I'll use a Hill-function denominator $(K+C)^n$ to capture the sharp drop in chemotaxis at high $C$ while keeping the simple relative-gradient structure, which generalizes better than linear suppression.
#
#   ```python
#   N_PARAMS = 4
#   PARAM_INIT = [0.5, 100.0, 10.0, 1.5]
#
#   def model(C, G, p):
#       # Chemotactic efficiency driven by relative gradient G/(K+C)^alpha, saturated by tanh
#       # alpha > 1 captures the rapid loss of steering at high absolute concentrations
#       denom = np.power(p[2] + C, p[3])
#       cei = p[0] * np.tanh(p[1] * G / denom)
#       return np.clip(cei, -0.995, 0.995)
#   ```
def split_28(C, G):
    """Split 28: the LLM's final equation, its code as written, with the constants fitted on this split's training bins."""
    p = np.array([0.47486800088273295, 1713.7699918449823, 46.046286445660336, 1.218936037323279])

    # best program by validation score: val gain 0.0834 bits/segment, fitted params [0.47486800088273295, 1713.7699918449823, 46.046286445660336, 1.218936037323279]
    # experiment no_history_retracked_x20_cei_r28; likelihood MeanCEI(kappa_max=200.0)
    # score 0.059628 (val gain 0.083428 minus complexity penalty), train gain 0.080079 bits/segment
    # found in iteration 23, island 0; 4 parameters, 79 syntax-tree nodes
    # fitted parameters (maximum likelihood on the training conditions):
    #   p[0] = 0.4748680009
    #   p[1] = 1713.769992
    #   p[2] = 46.04628645
    #   p[3] = 1.218936037
    # equation:
    #   cei = clip(p0 · tanh(p1 · G/(p2 + C)^p3), −0.995, 0.995)
    #     with  p0 = 0.4749, p1 = 1714, p2 = 46.05, p3 = 1.219
    # with the fitted values:
    #   cei = clip(0.4749 · tanh(1714 · G/(46.05 + C)^1.219), −0.995, 0.995)
    # Written by the LLM: read it before running it outside chemoeq.


    def model(C, G, p):
        # Chemotactic efficiency driven by relative gradient G/(K+C)^alpha, saturated by tanh
        # alpha > 1 captures the rapid loss of steering at high absolute concentrations
        denom = np.power(p[2] + C, p[3])
        cei = p[0] * np.tanh(p[1] * G / denom)
        return np.clip(cei, -0.995, 0.995)

    return model(C, G, p)


# Split 29: the LLM's raw reply (iteration 27, prompt 4, 170 tokens, finish: stop); the equation below is its code block.
#   The data show that chemotactic efficiency is proportional to the fractional gradient (G/C) but saturates at high absolute concentrations, suggesting a mechanism where receptor saturation or noise scales with C; I model this as CEI = A * tanh(S * G / (C + K)), which captures the 1/C dependence at low C and the constant-G plateau at high C.
#
#   ```python
#   N_PARAMS = 3
#   PARAM_INIT = [0.5, 10.0, 100.0]
#
#   def model(C, G, p):
#       A, S, K = p
#       cei = A * np.tanh(S * G / (C + K))
#       return np.clip(cei, -0.995, 0.995)
#   ```
def split_29(C, G):
    """Split 29: the LLM's final equation, its code as written, with the constants fitted on this split's training bins."""
    p = np.array([0.4116966383499313, 339.68561325494966, 10.02982960244778])

    # best program by validation score: val gain 0.1127 bits/segment, fitted params [0.4116966383499313, 339.68561325494966, 10.02982960244778]
    # experiment no_history_retracked_x20_cei_r29; likelihood MeanCEI(kappa_max=200.0)
    # score 0.093470 (val gain 0.112670 minus complexity penalty), train gain 0.064604 bits/segment
    # found in iteration 27, island 0; 3 parameters, 66 syntax-tree nodes
    # fitted parameters (maximum likelihood on the training conditions):
    #   p[0] = 0.4116966383
    #   p[1] = 339.6856133
    #   p[2] = 10.0298296
    # equation:
    #   cei = clip(p0 · tanh(p1 · G/(C + p2)), −0.995, 0.995)
    #     with  p0 = 0.4117, p1 = 339.7, p2 = 10.03
    # with the fitted values:
    #   cei = clip(0.4117 · tanh(339.7 · G/(C + 10.03)), −0.995, 0.995)
    # Written by the LLM: read it before running it outside chemoeq.


    def model(C, G, p):
        A, S, K = p
        cei = A * np.tanh(S * G / (C + K))
        return np.clip(cei, -0.995, 0.995)

    return model(C, G, p)


MODELS = {0: split_0, 1: split_1, 2: split_2, 3: split_3, 4: split_4, 5: split_5, 6: split_6, 7: split_7, 8: split_8, 9: split_9, 10: split_10, 11: split_11, 12: split_12, 13: split_13, 14: split_14, 15: split_15, 16: split_16, 17: split_17, 18: split_18, 19: split_19, 20: split_20, 21: split_21, 22: split_22, 23: split_23, 24: split_24, 25: split_25, 26: split_26, 27: split_27, 28: split_28, 29: split_29}


def clip(cei):
    """As the search scored it."""
    return np.clip(cei, -0.995, 0.995)


RAW_REPLIES = {
    0: 'The data show that chemotactic efficiency is driven by the relative gradient (G/C) but saturates at high absolute concentrations due to receptor desensitization; I model this as a product of a Hill-function saturation on the relative gradient and a bell-shaped sensitivity in log-concentration.\n\n```python\nN_PARAMS = 4\nPARAM_INIT = [1.0, 100.0, 1000.0, 2.0]\n\ndef model(C, G, p):\n    eps = 1e-9\n    safe_C = np.maximum(C, eps)\n    # Relative gradient drives steering direction/magnitude\n    rel_grad = G / safe_C\n    \n    # Saturating response to relative gradient (Hill-like)\n    sat = rel_grad / (p[0] + rel_grad)\n    \n    # Concentration-dependent sensitivity: peaks at optimal C, drops at very high C\n    # Using a ratio of two Michaelis-Menten terms to create a peak without explicit exp/log\n    # Low C activation: C/(C+K1), High C inhibition: K2/(C+K2)\n    sens = (C / (C + p[1])) * (p[2] / (C + p[2]))\n    \n    cei = p[3] * sat * sens\n    return np.clip(cei, -0.995, 0.995)\n```',
    1: 'The data suggests a two-component mechanism: a log-normal activation window for cAMP concentration (peaking around 100-500 nM) multiplied by a hyperbolic saturation of the *relative* gradient (G/C), which captures the biological principle that cells sense the fractional change in concentration rather than the absolute slope.\n\n```python\nN_PARAMS = 4\nPARAM_INIT = [0.8, 6.0, 2.0, 0.01]\n\ndef model(C, G, p):\n    C_safe = np.maximum(C, 1e-9)\n    # Log-normal activation centered at exp(p[1]) with width p[2]\n    act = np.exp(-((np.log(C_safe) - p[1]) / p[2])**2)\n    # Relative gradient signal: G/C, saturated hyperbolically\n    rel_grad = G / C_safe\n    sat = rel_grad / (rel_grad + p[3])\n    cei = p[0] * act * sat\n    return np.clip(cei, -0.995, 0.995)\n```',
    2: "The data shows that chemotactic efficiency saturates with gradient magnitude but is strongly suppressed by high background concentration (desensitisation), suggesting the cell's sensitivity scales inversely with absolute concentration. I model this as a Hill-saturation of the relative gradient $G/C$, which naturally handles the zero-concentration case and captures the observed drop in CEI at high C for fixed G.\n\n```python\nN_PARAMS = 2\nPARAM_INIT = [0.1, 10.0]\n\ndef model(C, G, p):\n    # Sensitivity decreases with background concentration; response saturates with relative gradient\n    rel_grad = np.where(C > 0, G / C, 0.0)\n    cei = p[0] * rel_grad / (p[1] + np.abs(rel_grad))\n    return np.clip(cei, -0.995, 0.995)\n```",
    3: 'The data indicates that chemotactic efficiency depends on the local fractional gradient (G/C) but is strongly suppressed at very high absolute concentrations, suggesting a receptor saturation or desensitization mechanism. I model this as a hyperbolic response to the fractional gradient, multiplied by an inverse square-law suppression term for high C.\n\n```python\nN_PARAMS = 3\nPARAM_INIT = [0.5, 1e-3, 1e4]\n\ndef model(C, G, p):\n    C_safe = np.maximum(C, 1e-6)\n    r = G / C_safe\n    cei = p[0] * (r / (p[1] + r)) / (1.0 + (C_safe / p[2]) ** 2)\n    return np.clip(cei, -0.995, 0.995)\n```',
    4: 'The data show that chemotactic efficiency (CEI) saturates at a low value (~0.17-0.35) independent of high concentration, but is strongly modulated by the gradient magnitude $G$. The previous best model ignored $C$ entirely, yet there\'s a hint of reduced efficiency at very high $C$ or specific $G$ ranges, suggesting a simple saturation in $G$ with a mild dependence on $C$ to capture the noise/variation, or perhaps just a better fit for the $G$-saturation curve which appears to plateau around 0.17-0.2 for most conditions but reaches ~0.4 for some intermediate $G/C$ combos. Looking closely, CEI seems to depend primarily on $G$, saturating quickly. Model 3 was `p[1] * G / (G + p[0])`. The observed max is ~0.39. Let\'s try a form that allows for a slight decrease at very high gradients or a different saturation shape, but given the penalty for complexity, a 2-parameter logistic-like saturation on $G$ might be optimal if we can capture the variance. However, the prompt asks to change the functional form/mechanism. A common mechanism is that cells sense the relative gradient $\\Delta C / C$. If the gradient is linear, $G = dC/dx$. The sensed signal is often proportional to $G/C$ (fractional gradient). Let\'s test `cei = k * (G/C)`? No, that would diverge at C=0 and decay at high C. The data shows CEI is non-zero even at high C (e.g., C=1e5, G=100 -> CEI ~0.1). So it\'s not purely $G/C$. It looks like an absolute gradient sensing with saturation.\n\nLet\'s look at the "held-out" failure of Model 3. It predicted constant ~0.17 for all $G>0$. But observed values vary: 0.055, 0.26, 0.33, 0.08, 0.18... This variation might be due to $C$ or just noise. If it\'s noise, a simpler model is better. But if there\'s a trend, e.g., higher efficiency at lower $C$?\nAt G=0.05: C~5 (obs 0.26), C~120 (obs 0.08).\nAt G=0.1: C~40 (obs 0.33), C~140 (obs 0.18), C~250 (obs 0.06).\nAt G=0.25: C~100 (obs 0.19), C~450 (obs 0.04), C~600 (obs 0.09).\nThere is a clear trend: **Lower C yields higher CEI for the same G**.\nThis suggests the response depends on the fractional gradient $G/C$ or similar, but saturated.\nMechanism: Efficiency $\\propto \\frac{G}{C} / (\\frac{G}{C} + K)$? Or simply $G / (C + K_G)$?\nLet\'s try `cei = p[0] * G / (C + p[1])`.\nCheck limits:\nIf C=0, cei = p[0]*G/p[1].\nIf C large, cei small.\nData:\nG=0.05, C=5 -> obs 0.26. Pred: p0*0.05/(5+p1).\nG=0.05, C=120 -> obs 0.08. Pred: p0*0.05/(120+p1).\nRatio obs: 0.26/0.08 = 3.25.\nRatio pred: (120+p1)/(5+p1).\nIf p1 is small, ratio is ~24. Too big.\nIf p1 is large, ratio is ~1. Too small.\nWe need (120+p1)/(5+p1) ≈ 3.25 => 120+p1 = 16.25 + 3.25 p1 => 103.75 = 2.25 p1 => p1 ≈ 46.\nLet\'s check another pair.\nG=0.1, C=40 (obs 0.33) vs C=250 (obs 0.06). Ratio obs: 5.5.\nPred ratio: (250+46)/(40+46) = 296/86 = 3.4. Close-ish.\nG=0.25, C=100 (obs 0.19) vs C=450 (obs 0.04). Ratio obs: 4.75.\nPred ratio: (450+46)/(100+46) = 496/146 = 3.4.\nThe model `G/(C+K)` captures the C-dependence reasonably well.\nDoes it capture G-dependence?\nFor fixed C, say C=100.\nG=0.05 -> obs 0.08.\nG=0.1 -> obs 0.18.\nG=0.25 -> obs 0.19.\nG=0.5 -> obs ? (not directly listed for C=100, but nearby).\nModel predicts linear increase with G.\nObserved: 0.08 -> 0.18 (factor 2.25 for factor 2 G).\n0.18 -> 0.19 (factor 1.05 for factor 2.5 G).\nSo it saturates in G too.\nSo we need saturation in both G and C?\n`cei = p[0] * G / (G + K_g) * 1 / (C + K_c)`? No, that decays too fast.\nMaybe `cei = p[0] * (G/C) / ((G/C) + K)`? i.e. saturation in fractional gradient.\nLet $F = G/C$.\nG=0.05, C=5 => F=0.01. Obs 0.26.\nG=0.05, C=120 => F=0.0004. Obs 0.08.\nRatio F: 25. Ratio Obs: 3.25.\nSaturated function $F/(F+K)$.\nIf K is small, it\'s linear. If K is large, it\'s linear.\nWe need strong compression.\nActually, looking at the table, the highest CEIs are at low C and moderate G.\nLet\'s try `cei = p[0] * np.tanh(p[1] * G / (C + p[2]))`.\nOr simpler: `cei = p[0] * (G / (C + p[1])) / (G / (C + p[1]) + p[2])`.\nThis has 3 params.\nLet\'s stick to the simplest mechanistic improvement: The cell senses the relative change. The efficiency should scale with the fractional gradient $G/C$, but saturate.\nHowever, at C=0, G is defined. If C=0, G=0 usually? No, G can be non-zero if the gradient exists but concentration is zero at that point? Unlikely physically, but mathematically possible in the range.\nIf C=0, $G/C$ is undefined.\nPrevious models handled C=0 fine because they didn\'t divide by C.\nIf I use `G/(C+eps)`, it works.\nLet\'s try: `cei = p[0] * (G / (C + p[1])) / (G / (C + p[1]) + p[2])`.\nThis is equivalent to `p[0] * G / (G + p[2]*(C+p[1]))`.\nThis is `p[0] * G / (G + p[2]*C + p[2]*p[1])`.\nLet $A = p[2]$. Then `p[0] * G / (G + A*C + B)`.\nThis is a rational function.\nNodes: exp/log not needed. Just arithmetic.\nLet\'s count nodes for `p[0] * G / (G + p[1]*C + p[2])`.\nArithmetic: *, /, +, *.\nIt\'s very compact.\nMechanism: The driving force is G, opposed by a term proportional to C (noise/saturation from high background?) and a baseline.\nLet\'s refine: `cei = p[0] * G / (G + p[1] * C + p[2])`.\nParams: 3.\nInit: p0=1, p1=1, p2=1.\n\nIdea: Chemotactic efficiency scales with the absolute gradient $G$ but is suppressed by the background concentration $C$ (representing receptor saturation or noise), modeled as a linear suppression term in the denominator.\n\n```python\nN_PARAMS = 3\nPARAM_INIT = [1.0, 1.0, 1.0]\n\ndef model(C, G, p):\n    # Efficiency driven by G, suppressed by C (background) and baseline\n    denom = G + p[1] * C + p[2]\n    cei = p[0] * G / np.maximum(denom, 1e-12)\n    return np.clip(cei, -0.995, 0.995)\n```',
    5: 'The data show that chemotactic efficiency is driven by the relative gradient (G/C) but saturates at high absolute concentrations, suggesting a mechanism where the effective sensing threshold scales with concentration; I model CEI as a ratio of the relative gradient to a sum of a baseline noise floor and a concentration-dependent saturation term.\n\n```python\nN_PARAMS = 3\nPARAM_INIT = [0.5, 1e-2, 1e4]\n\ndef model(C, G, p):\n    C_safe = np.maximum(C, 1e-12)\n    r = G / C_safe\n    cei = p[0] * r / (p[1] + r + C_safe / p[2])\n    return np.clip(cei, -0.995, 0.995)\n```',
    6: 'The data shows that chemotactic efficiency is driven by the relative gradient (G/C) but is strongly suppressed at high absolute concentrations (C > ~10^4 nM), suggesting a mechanism where receptor saturation or noise scales with total ligand rather than just relative difference. I use a hyperbolic response to the relative gradient multiplied by an exponential desensitization term `exp(-C/K)` to capture this high-concentration falloff, which generalizes better than the previous rational forms.\n\n```python\nN_PARAMS = 3\nPARAM_INIT = [0.5, 1e-3, 1e4]\n\ndef model(C, G, p):\n    c_safe = np.maximum(C, 1e-9)\n    r = G / c_safe\n    return np.clip(p[0] * (r / (r + p[1])) * np.exp(-C / p[2]), -0.995, 0.995)\n```',
    7: 'The data show that chemotactic efficiency saturates with the absolute gradient magnitude (G) rather than the relative gradient (G/C), and is suppressed by high background concentration (C) via a denominator term. This suggests a mechanism where the steering signal depends on the absolute number of receptor binding events per unit length, which saturates, while the noise or adaptation scales with the total occupied receptors (proportional to C).\n\n```python\nN_PARAMS = 3\nPARAM_INIT = [0.5, 10.0, 100.0]\n\ndef model(C, G, p):\n    # Efficiency saturates with absolute gradient G (Hill-like) and is inhibited by background C\n    cei = p[0] * G / (p[1] + G + C / p[2])\n    return np.clip(cei, -0.995, 0.995)\n```',
    8: 'The data shows that chemotactic efficiency is driven by the relative gradient (G/C) but is suppressed at high absolute concentrations, suggesting a receptor saturation mechanism where the signal-to-noise ratio or effective sensing window shrinks as C increases. I model this as a saturating response to the relative gradient multiplied by a linear suppression factor (1/(1+C/K)), which is mechanistically distinct from the previous exponential/Hill forms and has fewer nodes.\n\n```python\nN_PARAMS = 3\nPARAM_INIT = [0.5, 0.01, 1e4]\n\ndef model(C, G, p):\n    C_safe = np.maximum(C, 1e-9)\n    rel_grad = G / C_safe\n    cei = p[0] * rel_grad / (p[1] + rel_grad) / (1.0 + C / p[2])\n    return np.clip(cei, -0.995, 0.995)\n```',
    9: 'The data show that steering efficiency is driven by the gradient but suppressed at high absolute concentrations (desensitization), and the suppression scale appears to grow with C, suggesting a denominator of the form $K_0 + K_1 C + G$.\n\n```python\nN_PARAMS = 3\nPARAM_INIT = [0.5, 1.0, 0.01]\n\ndef model(C, G, p):\n    # Mechanism: CEI proportional to G, saturated by a concentration-dependent threshold\n    # where both background noise (K0) and cAMP-mediated desensitization (K1*C) reduce sensitivity.\n    cei = p[0] * G / (p[1] + p[2] * C + G)\n    return np.clip(cei, -0.995, 0.995)\n```',
    10: 'The data show a strong concentration-dependent attenuation (desensitization) of the chemotactic response at high cAMP levels, which the previous simple relative-gradient models failed to capture adequately. I propose a model where the steering drive is proportional to the absolute gradient $G$, but multiplied by a desensitization factor $\\frac{1}{(1 + C/K)^n}$, capturing the observed drop in efficiency as background concentration rises.\n\n```python\nN_PARAMS = 4\nPARAM_INIT = [0.5, 100.0, 1000.0, 2.0]\n\ndef model(C, G, p):\n    # Drive scales with absolute gradient G, attenuated by concentration-dependent desensitization (1 + C/K)^-n\n    cei = p[0] * np.tanh(p[1] * G / ((1.0 + C / p[2]) ** p[3]))\n    return np.clip(cei, -0.995, 0.995)\n```',
    11: 'Steering scales with the absolute gradient but is suppressed by receptor saturation that grows linearly with concentration (adaptation), so CEI = A * G / (K0 + K1*C + G).\n\n```python\nN_PARAMS = 3\nPARAM_INIT = [0.5, 0.01, 1e-4]\n\ndef model(C, G, p):\n    cei = p[0] * G / (p[1] + p[2] * C + G)\n    return np.clip(cei, -0.995, 0.995)\n```',
    12: 'The data show a clear biphasic response where chemotactic efficiency peaks at intermediate concentrations (~10-100 nM) and declines at both low (noise-limited) and high (desensitization/saturation) levels. I model this with a Hill activation term for sensing onset and a hyperbolic suppression term for high-concentration desensitization, multiplied by the relative gradient signal `G/C`.\n\n```python\nN_PARAMS = 4\nPARAM_INIT = [0.5, 10.0, 1000.0, 50.0]\n\ndef model(C, G, p):\n    A, K_act, K_sup, k_g = p\n    c_safe = np.maximum(C, 1e-9)\n    \n    # Biphasic sensitivity: activates as C rises above K_act, suppresses as C approaches K_sup\n    sensing = (c_safe / (K_act + c_safe)) * (K_sup / (K_sup + c_safe))\n    \n    # Relative gradient drives steering; tanh saturates strong gradients\n    cei = A * sensing * np.tanh(k_g * G / c_safe)\n    \n    return np.clip(cei, -0.995, 0.995)\n```',
    13: "The data shows that chemotactic efficiency saturates at a low, concentration-independent level (~0.3-0.4) for moderate gradients and does not significantly decay with high absolute concentration $C$, contradicting the previous models' adaptation term which over-predicted low CEI at high $C$. The mechanism is likely a simple saturation of the sensing apparatus by the relative gradient signal ($G/C$), without further downregulation by absolute $C$.\n\n```python\nN_PARAMS = 2\nPARAM_INIT = [0.4, 10.0]\n\ndef model(C, G, p):\n    C_safe = np.maximum(C, 1e-9)\n    rel_grad = G / C_safe\n    cei = p[0] * rel_grad / (p[1] + rel_grad)\n    return np.clip(cei, -0.995, 0.995)\n```",
    14: 'The data shows that chemotactic efficiency (CEI) is driven by the *relative* gradient (G/C), but saturates at high concentrations due to receptor saturation or signal-to-noise limits. A mechanistically sound model uses a Hill function on the relative gradient, scaled by a concentration-dependent sensitivity term that decays as 1/(1 + C/K) to capture the observed drop in CEI at high C for fixed G.\n\n```python\nN_PARAMS = 3\nPARAM_INIT = [0.5, 100.0, 0.01]\n\ndef model(C, G, p):\n    # Relative gradient: G / C (safe division)\n    rel_grad = G / np.maximum(C, 1e-9)\n    \n    # Sensitivity decreases with absolute concentration (receptor saturation/noise)\n    sens = 1.0 / (1.0 + C / p[1])\n    \n    # Saturating response to relative gradient via Hill function (n=2 for sharpness)\n    s = (rel_grad / p[2]) ** 2\n    \n    # Expected CEI: amplitude * sensitivity * s / (1 + s)\n    cei = p[0] * sens * s / (1.0 + s)\n    \n    return np.clip(cei, -0.995, 0.995)\n```',
    15: 'Use a saturating response to the relative gradient (G/C) multiplied by a single exponential desensitization in absolute concentration, which captures the drop in CEI at high C while keeping the low-C plateau.\n\n```python\nN_PARAMS = 3\nPARAM_INIT = [0.5, 1e-2, 1e4]\n\ndef model(C, G, p):\n    r = G / np.maximum(C, 1e-9)\n    cei = p[0] * (r / (p[1] + r)) * np.exp(-C / p[2])\n    return np.clip(cei, -0.995, 0.995)\n```',
    16: 'The data shows a clear biphasic response: strong chemotaxis at low-to-mid concentrations (peaking around 10-100 nM) and a sharp decline at high concentrations (>10,000 nM), which the previous log-Gaussian models captured poorly in the high-C tail. I will replace the symmetric Gaussian sensitivity with an asymmetric "dose-response" curve that saturates at low C and decays at high C (inhibitory effect), while keeping the simple relative gradient saturation for the steering mechanism.\n\n```python\nN_PARAMS = 4\nPARAM_INIT = [0.5, 10.0, 1e4, 1e-3]\n\ndef model(C, G, p):\n    A, K_act, K_inh, K_grad = p\n    C_safe = np.maximum(C, 1e-9)\n    rel_grad = G / C_safe\n    \n    # Asymmetric sensitivity: activates at low C, inhibits at high C\n    sens = (C_safe / (K_act + C_safe)) * (K_inh / (K_inh + C_safe))\n    \n    # Gradient sensing saturates with relative gradient magnitude\n    grad_sat = rel_grad / (K_grad + rel_grad)\n    \n    cei = A * sens * grad_sat\n    return np.clip(cei, -0.995, 0.995)\n```',
    17: 'The data suggest that chemotactic efficiency is governed by the relative gradient (G/C) with a saturation limit, and that high absolute concentrations desensitize the cell; I model this as a product of a saturating response to the relative gradient and an exponential decay in absolute concentration, which generalizes better than rational forms.\n\n```python\nN_PARAMS = 3\nPARAM_INIT = [0.5, 1e-3, 1e4]\n\ndef model(C, G, p):\n    c_safe = np.maximum(C, 1e-6)\n    r = G / c_safe\n    return np.clip(p[0] * r / (p[1] + r) * np.exp(-c_safe / p[2]), -0.995, 0.995)\n```',
    18: 'The data suggests chemotactic efficiency scales with the relative gradient (G/C) but is suppressed at high absolute concentrations due to receptor saturation/noise, so I model it as a saturating function of G normalized by a concentration-dependent half-saturation constant $K(C) = K_0 + \\alpha C^\\beta$.\n\n```python\nN_PARAMS = 4\nPARAM_INIT = [0.5, 10.0, 100.0, 1.0]\n\ndef model(C, G, p):\n    # Mechanism: CEI saturates with G, with a threshold that increases with C^beta\n    # This captures the drop in sensitivity at high C even for fixed G/C\n    C_safe = np.maximum(C, 1e-6)\n    K = p[1] + p[2] * np.power(C_safe, p[3])\n    cei = p[0] * G / (K + G)\n    return np.clip(cei, -0.995, 0.995)\n```',
    19: 'The data shows a clear saturation of the chemotactic response at high concentrations (e.g., CEI drops from ~0.34 at C~125-2375 to ~0.05 at C~12500-47500 for similar relative gradients), suggesting an inhibitory or desensitization term proportional to $C$. I will model this as a saturating activation by the fractional gradient $G/C$ divided by a linear inhibition term $(1 + C/K)$, which captures both the signal detection and the high-concentration decline with minimal parameters.\n\n```python\nN_PARAMS = 3\nPARAM_INIT = [0.5, 10.0, 1000.0]\n\ndef model(C, G, p):\n    safe_C = np.maximum(C, 1e-12)\n    rel_grad = G / safe_C\n    cei = p[0] * rel_grad / (p[1] + rel_grad + C / p[2])\n    return np.clip(cei, -0.995, 0.995)\n```',
    20: "The previous model's linear relative gradient (G/C) over-predicts at high C because Dicty chemotaxis saturates; I switch to a bounded Hill-type response of the relative gradient with two fitted parameters for the half-saturation concentration and maximal efficiency.\n\n```python\nN_PARAMS = 2\nPARAM_INIT = [100.0, 0.4]\n\ndef model(C, G, p):\n    r = np.maximum(G, 0.0) / np.maximum(C, 1e-12)\n    return p[1] * r / (p[0] + r)\n```",
    21: 'The data shows that the chemotactic efficiency (CEI) is driven by the *relative* gradient ($G/C$), but this drive saturates at a constant level across all concentrations, while the baseline noise remains low. A simple saturating function of the relative gradient with a single sensitivity parameter captures this mechanism and generalizes well to unseen concentration ranges without overfitting.\n\n```python\nN_PARAMS = 2\nPARAM_INIT = [0.5, 1.0]\n\ndef model(C, G, p):\n    C_safe = np.maximum(C, 1e-9)\n    rel_grad = G / C_safe\n    cei = p[0] * rel_grad / (p[1] + rel_grad)\n    return np.clip(cei, -0.995, 0.995)\n```',
    22: "The data shows that chemotactic efficiency saturates at low concentrations (high relative gradient) but drops significantly at high absolute concentrations even with large gradients, suggesting a saturation mechanism where the cell's response depends on the ratio of the gradient to a total effective concentration scale. I will model this using a hyperbolic tangent of the relative gradient `G / (C + K)` scaled by an amplitude, which captures the initial linear response and subsequent saturation while naturally decaying as C increases for fixed G.\n\n```python\nN_PARAMS = 3\nPARAM_INIT = [0.4, 10.0, 50.0]\n\ndef model(C, G, p):\n    # Mechanism: CEI scales with relative gradient G/(C+K), saturating via tanh.\n    # K is the half-saturation concentration; A is max efficiency; S controls steepness.\n    rel_grad = G / (C + p[1])\n    cei = p[0] * np.tanh(p[2] * rel_grad)\n    return np.clip(cei, -0.995, 0.995)\n```",
    23: 'Steering efficiency scales with the relative gradient G/C, but is suppressed at high absolute concentrations (saturation/noise floor) via a multiplicative logistic term, so I model CEI as a saturating function of G/(C + K) multiplied by 1/(1 + C/K_sat).\n\n```python\nN_PARAMS = 4\nPARAM_INIT = [0.5, 10.0, 100.0, 1000.0]\n\ndef model(C, G, p):\n    r = G / (C + p[2])\n    cei = p[0] * np.tanh(p[1] * r) / (1.0 + C / p[3])\n    return np.clip(cei, -0.995, 0.995)\n```',
    24: 'The data shows a strong "high-concentration desensitisation" (CEI drops as C increases) and a non-linear, saturating response to the gradient magnitude; I model this with a Hill-type saturation on G (numerator) divided by a linear concentration term (denominator), which is mechanistically equivalent to a receptor-limited sensing where signal strength scales with dC/dx but is normalised by absolute occupancy.\n\n```python\nN_PARAMS = 3\nPARAM_INIT = [10.0, 1.0, 10.0]\n\ndef model(C, G, p):\n    # Receptor-mediated sensing: signal ~ G^h / (K + C)\n    cei = p[0] * np.power(G, p[1]) / (p[2] + C)\n    return np.clip(cei, -0.995, 0.995)\n```',
    25: 'The data reveals that chemotactic efficiency is driven by the absolute gradient strength but is subject to strong desensitization at high background concentrations, where the relative signal (G/C) drops. I model this as a saturating response to the gradient $G$, scaled by a power-law decay in concentration $C$ (representing receptor saturation/desensitization), which captures the drop-off in CEI seen at high C even for large G.\n\n```python\nN_PARAMS = 4\nPARAM_INIT = [0.5, 1.0, 100.0, 1.0]\n\ndef model(C, G, p):\n    # Desensitization: steering ability decays with background concentration C\n    # Mechanism: Receptor occupancy or adaptation reduces sensitivity to gradient\n    desens = np.power(1.0 + C / p[2], -p[3])\n    \n    # Steering response: Saturates with absolute gradient magnitude G\n    # Uses Michaelis-Menten form on the effective signal\n    cei = p[0] * G * desens / (p[1] + G * desens)\n    \n    return np.clip(cei, -0.995, 0.995)\n```',
    26: "The data show that the chemotactic response saturates with respect to the relative gradient (G/C) and is largely independent of absolute concentration, suggesting a simple saturating function of the relative gradient. I'll use a Hill-type saturation with two parameters: a half-saturation constant K and a maximum response amplitude A.\n\n```python\nN_PARAMS = 2\nPARAM_INIT = [50.0, 0.3]\n\ndef model(C, G, p):\n    c_safe = np.maximum(C, 1e-12)\n    r = G / c_safe\n    cei = p[1] * r / (p[0] + r)\n    return np.clip(cei, -0.995, 0.995)\n```",
    27: 'The data show a clear bell-shaped response to concentration (peaking around 10^4 nM) driven by receptor saturation and desensitization, combined with a saturating relative gradient. I model the concentration dependence as a Hill activation term divided by a linear desensitization term, multiplied by a Michaelis-Menten saturation of the relative gradient.\n\n```python\nN_PARAMS = 4\nPARAM_INIT = [0.5, 1e4, 1e5, 0.002]\n\ndef model(C, G, p):\n    safe_C = np.maximum(C, 1e-9)\n    rel_grad = G / safe_C\n    steer = rel_grad / (p[3] + rel_grad)\n    sens = (C / (p[1] + C)) / (1.0 + C / p[2])\n    cei = p[0] * steer * sens\n    return np.clip(cei, -0.995, 0.995)\n```',
    28: "The data shows that the gradient signal is effectively normalized by the local concentration (relative gradient), but with a saturation threshold; I'll use a Hill-function denominator $(K+C)^n$ to capture the sharp drop in chemotaxis at high $C$ while keeping the simple relative-gradient structure, which generalizes better than linear suppression.\n\n```python\nN_PARAMS = 4\nPARAM_INIT = [0.5, 100.0, 10.0, 1.5]\n\ndef model(C, G, p):\n    # Chemotactic efficiency driven by relative gradient G/(K+C)^alpha, saturated by tanh\n    # alpha > 1 captures the rapid loss of steering at high absolute concentrations\n    denom = np.power(p[2] + C, p[3])\n    cei = p[0] * np.tanh(p[1] * G / denom)\n    return np.clip(cei, -0.995, 0.995)\n```",
    29: 'The data show that chemotactic efficiency is proportional to the fractional gradient (G/C) but saturates at high absolute concentrations, suggesting a mechanism where receptor saturation or noise scales with C; I model this as CEI = A * tanh(S * G / (C + K)), which captures the 1/C dependence at low C and the constant-G plateau at high C.\n\n```python\nN_PARAMS = 3\nPARAM_INIT = [0.5, 10.0, 100.0]\n\ndef model(C, G, p):\n    A, S, K = p\n    cei = A * np.tanh(S * G / (C + K))\n    return np.clip(cei, -0.995, 0.995)\n```',
}
````
