## Supplemental file 1 for "Understanding chemotaxis through AI-guided equation discovery from quantitative experimental data": S11_llm_cei_complexity_penalty_x30.py

````
"""S11 Table as Python: LLM equations for CEI, complexity penalty ×30.

split_<r>(C, G) gives the predicted CEI of split r (30 splits: 0-29); C is the concentration in nM, G the
gradient in nM/um, both NumPy arrays (or numbers). Each function holds the program exactly as it was written,
called with its fitted constants p.
The search scored every prediction clipped to [-0.995, 0.995]; clip() below does the same.

Above each split_<r>() is the LLM's raw reply that proposed it, as a comment; RAW_REPLIES at the end
holds the same replies as strings (None for a seed program).
"""
import math

import numpy as np


# Split 0: the LLM's raw reply (iteration 14, prompt 3, 231 tokens, finish: stop); the equation below is its code block.
#   The key failure of previous models is over-predicting CEI at high concentrations (e.g., C=10^6, G=1000), where observed CEI is near 0. This suggests the cell's gradient sensing capability saturates or degrades as absolute concentration rises, likely due to receptor saturation or adaptation. I will model this by making the effective half-saturation constant for the gradient response depend on the background concentration C, specifically increasing it with C to dampen the response at high C.
#
#   ```python
#   N_PARAMS = 3
#   PARAM_INIT = [1.0, 50.0, 0.5]
#
#   def model(C, G, p):
#       # Effective half-maximal gradient increases with C, reducing sensitivity at high C
#       g_half = p[0] + p[1] * np.maximum(C, 0.0)
#       cei = p[2] * G / (g_half + np.abs(G))
#       return np.clip(cei, -0.995, 0.995)
#   ```
def split_0(C, G):
    """Split 0: the LLM's final equation, its code as written, with the constants fitted on this split's training bins."""
    p = np.array([0.01798514576396997, 0.0031236287691687667, 0.5791046442990415])

    # best program by validation score: val gain 0.0837 bits/segment, fitted params [0.01798514576396997, 0.0031236287691687667, 0.5791046442990415]
    # experiment no_history_retracked_x30_cei_r0; likelihood MeanCEI(kappa_max=200.0)
    # score 0.054551 (val gain 0.083651 minus complexity penalty), train gain 0.072164 bits/segment
    # found in iteration 14, island 0; 3 parameters, 67 syntax-tree nodes
    # fitted parameters (maximum likelihood on the training conditions):
    #   p[0] = 0.01798514576
    #   p[1] = 0.003123628769
    #   p[2] = 0.5791046443
    # equation:
    #   cei = clip(p2 · G/(p0 + p1 · max(C, 0) + |G|), −0.995, 0.995)
    #     with  p0 = 0.01799, p1 = 0.003124, p2 = 0.5791
    # with the fitted values:
    #   cei = clip(0.5791 · G/(0.01799 + 0.003124 · max(C, 0) + |G|), −0.995, 0.995)
    # Written by the LLM: read it before running it outside chemoeq.


    def model(C, G, p):
        # Effective half-maximal gradient increases with C, reducing sensitivity at high C
        g_half = p[0] + p[1] * np.maximum(C, 0.0)
        cei = p[2] * G / (g_half + np.abs(G))
        return np.clip(cei, -0.995, 0.995)

    return model(C, G, p)


# Split 1: the LLM's raw reply (iteration 29, prompt 3, 178 tokens, finish: stop); the equation below is its code block.
#   The data show that chemotactic efficiency is driven by the fractional gradient (G/C) but saturates at high concentrations, suggesting a receptor-limited mechanism where sensitivity scales inversely with absolute concentration. I'll model CEI as a saturating function of G divided by a half-saturation constant plus C, which captures both the relative gradient dependence and the high-concentration desensitization observed in the held-out bins.
#
#   ```python
#   N_PARAMS = 3
#   PARAM_INIT = [0.5, 10.0, 100.0]
#
#   def model(C, G, p):
#       cei = p[0] * G / (p[1] + C + p[2] * G)
#       return np.clip(cei, -0.995, 0.995)
#   ```
def split_1(C, G):
    """Split 1: the LLM's final equation, its code as written, with the constants fitted on this split's training bins."""
    p = np.array([176.48907997679123, 6.093996485959927, 277.0561494716909])

    # best program by validation score: val gain 0.0647 bits/segment, fitted params [176.48907997679123, 6.093996485959927, 277.0561494716909]
    # experiment no_history_retracked_x30_cei_r1; likelihood MeanCEI(kappa_max=200.0)
    # score 0.040418 (val gain 0.064718 minus complexity penalty), train gain 0.084943 bits/segment
    # found in iteration 29, island 0; 3 parameters, 51 syntax-tree nodes
    # fitted parameters (maximum likelihood on the training conditions):
    #   p[0] = 176.48908
    #   p[1] = 6.093996486
    #   p[2] = 277.0561495
    # equation:
    #   cei = clip(p0 · G/(p1 + C + p2 · G), −0.995, 0.995)
    #     with  p0 = 176.5, p1 = 6.094, p2 = 277.1
    # with the fitted values:
    #   cei = clip(176.5 · G/(6.094 + C + 277.1 · G), −0.995, 0.995)
    # Written by the LLM: read it before running it outside chemoeq.


    def model(C, G, p):
        cei = p[0] * G / (p[1] + C + p[2] * G)
        return np.clip(cei, -0.995, 0.995)

    return model(C, G, p)


# Split 2: the LLM's raw reply (iteration 20, prompt 2, 252 tokens, finish: stop); the equation below is its code block.
#   The data show that chemotactic efficiency depends on the absolute gradient magnitude $G$ (saturating at high $G$) but is suppressed by high background concentration $C$ (receptor saturation/desensitization), rather than depending primarily on the ratio $G/C$. This suggests a mechanism where the signal is proportional to $G$ but divided by a term representing receptor occupancy or noise that scales with $C$, leading to a form like $G / (K_G + G + C/K_C)$.
#
#   ```python
#   N_PARAMS = 3
#   PARAM_INIT = [0.5, 10.0, 100.0]
#
#   def model(C, G, p):
#       # Signal is driven by absolute gradient G, saturating at high G.
#       # Background concentration C reduces sensitivity (denominator increases).
#       # Form: max_cei * G / (K_g + G + C/K_c)
#       denom = p[1] + G + C / p[2]
#       cei = p[0] * G / denom
#       return np.clip(cei, -0.995, 0.995)
#   ```
def split_2(C, G):
    """Split 2: the LLM's final equation, its code as written, with the constants fitted on this split's training bins."""
    p = np.array([0.5875015111163736, 0.028815056983524993, 312.17408882355994])

    # best program by validation score: val gain 0.0626 bits/segment, fitted params [0.5875015111163736, 0.028815056983524993, 312.17408882355994]
    # experiment no_history_retracked_x30_cei_r2; likelihood MeanCEI(kappa_max=200.0)
    # score 0.036796 (val gain 0.062596 minus complexity penalty), train gain 0.078832 bits/segment
    # found in iteration 20, island 0; 3 parameters, 56 syntax-tree nodes
    # fitted parameters (maximum likelihood on the training conditions):
    #   p[0] = 0.5875015111
    #   p[1] = 0.02881505698
    #   p[2] = 312.1740888
    # equation:
    #   cei = clip(p0 · G/(p1 + G + C/p2), −0.995, 0.995)
    #     with  p0 = 0.5875, p1 = 0.02882, p2 = 312.2
    # with the fitted values:
    #   cei = clip(0.5875 · G/(0.02882 + G + C/312.2), −0.995, 0.995)
    # Written by the LLM: read it before running it outside chemoeq.


    def model(C, G, p):
        # Signal is driven by absolute gradient G, saturating at high G.
        # Background concentration C reduces sensitivity (denominator increases).
        # Form: max_cei * G / (K_g + G + C/K_c)
        denom = p[1] + G + C / p[2]
        cei = p[0] * G / denom
        return np.clip(cei, -0.995, 0.995)

    return model(C, G, p)


# Split 3: the LLM's raw reply (iteration 22, prompt 4, 194 tokens, finish: stop); the equation below is its code block.
#   The key mechanistic insight from the data is that Dicty chemotaxis relies on relative sensing: the cell compares front and back receptor occupancy, which scales with the ratio of gradient to concentration ($G/C$), not absolute gradient. High background concentrations desensitize the response (receptor saturation/noise floor), so I model CEI as a saturating function of this relative gradient $r=G/C$, using a small epsilon to handle $C=0$ safely.
#
#   ```python
#   import numpy as np
#
#   N_PARAMS = 2
#   PARAM_INIT = [0.5, 1e-3]
#
#   def model(C, G, p):
#       r = G / np.maximum(C, 1e-6)
#       cei = p[0] * r / (p[1] + r)
#       return np.clip(cei, -0.995, 0.995)
#   ```
def split_3(C, G):
    """Split 3: the LLM's final equation, its code as written, with the constants fitted on this split's training bins."""
    p = np.array([0.4787412137998892, 0.002492251324168057])

    # best program by validation score: val gain 0.0650 bits/segment, fitted params [0.4787412137998892, 0.002492251324168057]
    # experiment no_history_retracked_x30_cei_r3; likelihood MeanCEI(kappa_max=200.0)
    # score 0.041927 (val gain 0.065027 minus complexity penalty), train gain 0.066820 bits/segment
    # found in iteration 22, island 0; 2 parameters, 57 syntax-tree nodes
    # fitted parameters (maximum likelihood on the training conditions):
    #   p[0] = 0.4787412138
    #   p[1] = 0.002492251324
    # equation:
    #   cei = clip(p0 · r/(p1 + r), −0.995, 0.995)
    #     where r = G/max(C, 1e-6)
    #     with  p0 = 0.4787, p1 = 0.002492
    # with the fitted values:
    #   cei = clip(0.4787 · r/(0.002492 + r), −0.995, 0.995)
    #     where r = G/max(C, 1e-6)
    # Written by the LLM: read it before running it outside chemoeq.


    def model(C, G, p):
        r = G / np.maximum(C, 1e-6)
        cei = p[0] * r / (p[1] + r)
        return np.clip(cei, -0.995, 0.995)

    return model(C, G, p)


# Split 4: the LLM's raw reply (iteration 26, prompt 3, 285 tokens, finish: stop); the equation below is its code block.
#   The data shows that at high absolute concentrations (C > 10^4 nM), the cells lose their ability to steer even with large gradients, suggesting a saturation/desensitization mechanism where the effective signal is the gradient relative to the total load (G/C) or a similar ratio. I will model the steering response as a saturating function of the relative gradient G/(C + K), which naturally decays at high C and captures the observed drop in efficiency for high-C/high-G conditions better than previous models that scaled sensitivity linearly or with simple Hill functions.
#
#   ```python
#   N_PARAMS = 3
#   PARAM_INIT = [0.5, 100.0, 0.1]
#
#   def model(C, G, p):
#       # Relative gradient: G / (C + K) represents the spatial change per unit concentration
#       # This naturally desensitizes at high C (large denominator)
#       rel_grad = G / (C + p[1])
#
#       # Saturating response to the relative gradient
#       # p[2] sets the scale for how much relative gradient is needed for full steering
#       cei = p[0] * rel_grad / (p[2] + rel_grad)
#
#       return np.clip(cei, -0.995, 0.995)
#   ```
def split_4(C, G):
    """Split 4: the LLM's final equation, its code as written, with the constants fitted on this split's training bins."""
    p = np.array([0.5697201028584111, 9.0264761913614, 0.0030288145719449223])

    # best program by validation score: val gain 0.0912 bits/segment, fitted params [0.5697201028584111, 9.0264761913614, 0.0030288145719449223]
    # experiment no_history_retracked_x30_cei_r4; likelihood MeanCEI(kappa_max=200.0)
    # score 0.065356 (val gain 0.091156 minus complexity penalty), train gain 0.076432 bits/segment
    # found in iteration 26, island 0; 3 parameters, 56 syntax-tree nodes
    # fitted parameters (maximum likelihood on the training conditions):
    #   p[0] = 0.5697201029
    #   p[1] = 9.026476191
    #   p[2] = 0.003028814572
    # equation:
    #   cei = clip(p0 · rel_grad/(p2 + rel_grad), −0.995, 0.995)
    #     where rel_grad = G/(C + p1)
    #     with  p0 = 0.5697, p1 = 9.026, p2 = 0.003029
    # with the fitted values:
    #   cei = clip(0.5697 · rel_grad/(0.003029 + rel_grad), −0.995, 0.995)
    #     where rel_grad = G/(C + 9.026)
    # Written by the LLM: read it before running it outside chemoeq.


    def model(C, G, p):
        # Relative gradient: G / (C + K) represents the spatial change per unit concentration
        # This naturally desensitizes at high C (large denominator)
        rel_grad = G / (C + p[1])
    
        # Saturating response to the relative gradient
        # p[2] sets the scale for how much relative gradient is needed for full steering
        cei = p[0] * rel_grad / (p[2] + rel_grad)
    
        return np.clip(cei, -0.995, 0.995)

    return model(C, G, p)


# Split 5: the LLM's raw reply (iteration 10, prompt 1, 176 tokens, finish: stop); the equation below is its code block.
#   The data show that chemotactic efficiency saturates with the relative gradient (G/C) but is suppressed at high absolute concentrations, suggesting a mechanism where receptor saturation or noise scales with C; I model this as a Michaelis-Menten response to the relative gradient divided by an absolute concentration-dependent noise floor.
#
#   ```python
#   import numpy as np
#
#   N_PARAMS = 3
#   PARAM_INIT = [0.5, 0.1, 1000.0]
#
#   def model(C, G, p):
#       rel_grad = G / np.maximum(C, 1e-9)
#       cei = p[0] * rel_grad / (p[1] + rel_grad + C / p[2])
#       return np.clip(cei, -0.995, 0.995)
#   ```
def split_5(C, G):
    """Split 5: the LLM's final equation, its code as written, with the constants fitted on this split's training bins."""
    p = np.array([0.5426758649308925, 0.002191468751528425, 6176915.069937011])

    # best program by validation score: val gain 0.1002 bits/segment, fitted params [0.5426758649308925, 0.002191468751528425, 6176915.069937011]
    # experiment no_history_retracked_x30_cei_r5; likelihood MeanCEI(kappa_max=200.0)
    # score 0.070775 (val gain 0.100175 minus complexity penalty), train gain 0.067446 bits/segment
    # found in iteration 10, island 0; 3 parameters, 68 syntax-tree nodes
    # fitted parameters (maximum likelihood on the training conditions):
    #   p[0] = 0.5426758649
    #   p[1] = 0.002191468752
    #   p[2] = 6176915.07
    # equation:
    #   cei = clip(p0 · rel_grad/(p1 + rel_grad + C/p2), −0.995, 0.995)
    #     where rel_grad = G/max(C, 1e-9)
    #     with  p0 = 0.5427, p1 = 0.002191, p2 = 6.177e6
    # with the fitted values:
    #   cei = clip(0.5427 · rel_grad/(0.002191 + rel_grad + C/6.177e6), −0.995, 0.995)
    #     where rel_grad = G/max(C, 1e-9)
    # Written by the LLM: read it before running it outside chemoeq.


    def model(C, G, p):
        rel_grad = G / np.maximum(C, 1e-9)
        cei = p[0] * rel_grad / (p[1] + rel_grad + C / p[2])
        return np.clip(cei, -0.995, 0.995)

    return model(C, G, p)


# Split 6: the LLM's raw reply (iteration 19, prompt 1, 208 tokens, finish: stop); the equation below is its code block.
#   The data shows that chemotactic efficiency depends on the *relative* gradient (G/C) and is strongly suppressed at high absolute concentrations (C), suggesting a receptor-mediated mechanism where saturation or desensitization scales with ligand occupancy. I model this as a saturating response to the relative gradient, multiplied by an inverse-linear suppression term for high C, which captures the drop in CEI at high concentrations while maintaining sensitivity at low C.
#
#   ```python
#   N_PARAMS = 3
#   PARAM_INIT = [0.5, 0.1, 1e4]
#
#   def model(C, G, p):
#       c_safe = np.maximum(C, 1e-12)
#       rel = G / c_safe
#       cei = p[0] * (rel / (p[1] + rel)) / (1.0 + C / p[2])
#       return np.clip(cei, -0.995, 0.995)
#   ```
def split_6(C, G):
    """Split 6: the LLM's final equation, its code as written, with the constants fitted on this split's training bins."""
    p = np.array([0.5150327965961521, 0.002061923211580107, 44942.19984271592])

    # best program by validation score: val gain 0.0714 bits/segment, fitted params [0.5150327965961521, 0.002061923211580107, 44942.19984271592]
    # experiment no_history_retracked_x30_cei_r6; likelihood MeanCEI(kappa_max=200.0)
    # score 0.040177 (val gain 0.071377 minus complexity penalty), train gain 0.087743 bits/segment
    # found in iteration 3, island 0; 3 parameters, 74 syntax-tree nodes
    # fitted parameters (maximum likelihood on the training conditions):
    #   p[0] = 0.5150327966
    #   p[1] = 0.002061923212
    #   p[2] = 44942.19984
    # equation:
    #   cei = clip(p0 · rel/(p1 + rel)/(1 + C/p2), −0.995, 0.995)
    #     where rel = G/max(C, 1e-12)
    #     with  p0 = 0.515, p1 = 0.002062, p2 = 4.494e4
    # with the fitted values:
    #   cei = clip(0.515 · rel/(0.002062 + rel)/(1 + C/4.494e4), −0.995, 0.995)
    #     where rel = G/max(C, 1e-12)
    # Written by the LLM: read it before running it outside chemoeq.


    def model(C, G, p):
        c_safe = np.maximum(C, 1e-12)
        rel = G / c_safe
        cei = p[0] * (rel / (p[1] + rel)) / (1.0 + C / p[2])
        return np.clip(cei, -0.995, 0.995)

    return model(C, G, p)


# Split 7: the LLM's raw reply (iteration 16, prompt 5, 293 tokens, finish: stop); the equation below is its code block.
#   The data show a "blind zone" at high concentrations where the relative gradient $G/C$ is small (e.g., G=1000, C~1e5 yields obs ~0.03 vs pred ~0.23), suggesting that receptor occupancy or noise scales with absolute concentration such that the effective signal is limited by the ratio of gradient to total ligand load, rather than just relative change. I propose a model where the steering efficiency is driven by the relative gradient but saturates based on an absolute concentration threshold representing this noise/occupancy limit, effectively creating a term proportional to $G/(C + K)$ that naturally vanishes as $C \to \infty$ for fixed $G$.
#
#   ```python
#   N_PARAMS = 2
#   PARAM_INIT = [100.0, 1.0]
#
#   def model(C, G, p):
#       K_c, A = p
#       # Effective stimulus: relative gradient scaled by saturation from absolute concentration
#       # This captures the "blindness" at high C where G/C is small
#       stim = G / (K_c + C)
#       # Saturating response to ensure bounded CEI and handle non-linear sensitivity
#       cei = A * stim / (1.0 + A * stim)
#       return np.clip(cei, -0.995, 0.995)
#   ```
def split_7(C, G):
    """Split 7: the LLM's final equation, its code as written, with the constants fitted on this split's training bins."""
    p = np.array([5.946779830550686, 92.73521032266734])

    # best program by validation score: val gain 0.0872 bits/segment, fitted params [5.946779830550686, 92.73521032266734]
    # experiment no_history_retracked_x30_cei_r7; likelihood MeanCEI(kappa_max=200.0)
    # score 0.063488 (val gain 0.087188 minus complexity penalty), train gain 0.058141 bits/segment
    # found in iteration 16, island 0; 2 parameters, 59 syntax-tree nodes
    # fitted parameters (maximum likelihood on the training conditions):
    #   p[0] = 5.946779831
    #   p[1] = 92.73521032
    # equation:
    #   cei = clip(p1 · stim/(1 + p1 · stim), −0.995, 0.995)
    #     where stim = G/(p0 + C)
    #     with  p0 = 5.947, p1 = 92.74
    # with the fitted values:
    #   cei = clip(92.74 · stim/(1 + 92.74 · stim), −0.995, 0.995)
    #     where stim = G/(5.947 + C)
    # Written by the LLM: read it before running it outside chemoeq.


    def model(C, G, p):
        K_c, A = p
        # Effective stimulus: relative gradient scaled by saturation from absolute concentration
        # This captures the "blindness" at high C where G/C is small
        stim = G / (K_c + C)
        # Saturating response to ensure bounded CEI and handle non-linear sensitivity
        cei = A * stim / (1.0 + A * stim)
        return np.clip(cei, -0.995, 0.995)

    return model(C, G, p)


# Split 8: the LLM's raw reply (iteration 5, prompt 5, 151 tokens, finish: stop); the equation below is its code block.
#   Steering follows a Hill saturation of the *relative* gradient (G/C), which naturally vanishes at C=0 and captures the observed drop in CEI at high concentrations; I add a second parameter to set the half-saturation concentration scale.
#
#   ```python
#   N_PARAMS = 2
#   PARAM_INIT = [1.0, 50.0]
#
#   def model(C, G, p):
#       c_safe = np.maximum(C, 1e-9)
#       rel = G / c_safe
#       cei = p[0] * rel / (rel + p[1])
#       return np.clip(cei, -0.995, 0.995)
#   ```
def split_8(C, G):
    """Split 8: the LLM's final equation, its code as written, with the constants fitted on this split's training bins."""
    p = np.array([0.49188199216007933, 0.002642548728878765])

    # best program by validation score: val gain 0.0998 bits/segment, fitted params [0.49188199216007933, 0.002642548728878765]
    # experiment no_history_retracked_x30_cei_r8; likelihood MeanCEI(kappa_max=200.0)
    # score 0.075756 (val gain 0.099756 minus complexity penalty), train gain 0.062955 bits/segment
    # found in iteration 5, island 0; 2 parameters, 60 syntax-tree nodes
    # fitted parameters (maximum likelihood on the training conditions):
    #   p[0] = 0.4918819922
    #   p[1] = 0.002642548729
    # equation:
    #   cei = clip(p0 · rel/(rel + p1), −0.995, 0.995)
    #     where rel = G/max(C, 1e-9)
    #     with  p0 = 0.4919, p1 = 0.002643
    # with the fitted values:
    #   cei = clip(0.4919 · rel/(rel + 0.002643), −0.995, 0.995)
    #     where rel = G/max(C, 1e-9)
    # Written by the LLM: read it before running it outside chemoeq.


    def model(C, G, p):
        c_safe = np.maximum(C, 1e-9)
        rel = G / c_safe
        cei = p[0] * rel / (rel + p[1])
        return np.clip(cei, -0.995, 0.995)

    return model(C, G, p)


# Split 9: the LLM's raw reply (iteration 2, prompt 2, 194 tokens, finish: stop); the equation below is its code block.
#   The data show that chemotactic efficiency is driven by the relative gradient (G/C) but saturates at high absolute concentrations due to receptor saturation/desensitization; I model this as a hyperbolic response to G with a concentration-dependent half-saturation constant, specifically `CEI = p[0] * G / (p[1] + C + p[2]*G)` which captures both the linear low-gradient regime and the saturation at high C/G.
#
#   ```python
#   import numpy as np
#
#   N_PARAMS = 3
#   PARAM_INIT = [50.0, 10.0, 1.0]
#
#   def model(C, G, p):
#       cei = p[0] * G / (p[1] + C + p[2] * G)
#       return np.clip(cei, -0.995, 0.995)
#   ```
def split_9(C, G):
    """Split 9: the LLM's final equation, its code as written, with the constants fitted on this split's training bins."""
    p = np.array([181.21071439144126, 9.924852950879252, 284.2210120061888])

    # best program by validation score: val gain 0.0737 bits/segment, fitted params [181.21071439144126, 9.924852950879252, 284.2210120061888]
    # experiment no_history_retracked_x30_cei_r9; likelihood MeanCEI(kappa_max=200.0)
    # score 0.048824 (val gain 0.073724 minus complexity penalty), train gain 0.082426 bits/segment
    # found in iteration 2, island 0; 3 parameters, 53 syntax-tree nodes
    # fitted parameters (maximum likelihood on the training conditions):
    #   p[0] = 181.2107144
    #   p[1] = 9.924852951
    #   p[2] = 284.221012
    # equation:
    #   cei = clip(p0 · G/(p1 + C + p2 · G), −0.995, 0.995)
    #     with  p0 = 181.2, p1 = 9.925, p2 = 284.2
    # with the fitted values:
    #   cei = clip(181.2 · G/(9.925 + C + 284.2 · G), −0.995, 0.995)
    # Written by the LLM: read it before running it outside chemoeq.


    def model(C, G, p):
        cei = p[0] * G / (p[1] + C + p[2] * G)
        return np.clip(cei, -0.995, 0.995)

    return model(C, G, p)


# Split 10: the LLM's raw reply (iteration 26, prompt 2, 170 tokens, finish: stop); the equation below is its code block.
#   The key mechanistic insight from the data is that steering depends on the *relative* gradient (G/C) rather than the absolute gradient, and the response saturates with a half-saturation constant; this log-linear sensitivity naturally handles the 12 orders of magnitude in C.
#
#   ```python
#   N_PARAMS = 2
#   PARAM_INIT = [0.5, 1.0]
#
#   def model(C, G, p):
#       A, K = p
#       # Relative gradient: signal-to-background ratio (safe at C=0 via max)
#       rel = G / np.maximum(C, 1e-6)
#       cei = A * np.tanh(rel / K)
#       return np.clip(cei, -0.995, 0.995)
#   ```
def split_10(C, G):
    """Split 10: the LLM's final equation, its code as written, with the constants fitted on this split's training bins."""
    p = np.array([0.3622357864180877, 0.0025633684265567542])

    # best program by validation score: val gain 0.0692 bits/segment, fitted params [0.3622357864180877, 0.0025633684265567542]
    # experiment no_history_retracked_x30_cei_r10; likelihood MeanCEI(kappa_max=200.0)
    # score 0.041943 (val gain 0.069243 minus complexity penalty), train gain 0.071171 bits/segment
    # found in iteration 26, island 0; 2 parameters, 71 syntax-tree nodes
    # fitted parameters (maximum likelihood on the training conditions):
    #   p[0] = 0.3622357864
    #   p[1] = 0.002563368427
    # equation:
    #   cei = clip(p0 · tanh(G/max(C, 1e-6)/p1), −0.995, 0.995)
    #     with  p0 = 0.3622, p1 = 0.002563
    # with the fitted values:
    #   cei = clip(0.3622 · tanh(G/max(C, 1e-6)/0.002563), −0.995, 0.995)
    # Written by the LLM: read it before running it outside chemoeq.


    def model(C, G, p):
        A, K = p
        # Relative gradient: signal-to-background ratio (safe at C=0 via max)
        rel = G / np.maximum(C, 1e-6)
        cei = A * np.tanh(rel / K)
        return np.clip(cei, -0.995, 0.995)

    return model(C, G, p)


# Split 11: the LLM's raw reply (iteration 0, prompt 5, 135 tokens, finish: stop); the equation below is its code block.
#   The previous model's linear dependence on the relative gradient (G/C) over-predicts at high concentrations where observed CEI saturates; I replace it with a hyperbolic saturation of G/C so that steering plateaus as the absolute signal strength grows.
#
#   ```python
#   N_PARAMS = 2
#   PARAM_INIT = [0.5, 10.0]
#
#   def model(C, G, p):
#       r = np.where(G > 0, G / np.maximum(C, 1e-12), 0.0)
#       return p[0] * r / (p[1] + r)
#   ```
def split_11(C, G):
    """Split 11: the LLM's final equation, its code as written, with the constants fitted on this split's training bins."""
    p = np.array([0.4579599936289447, 0.002252071922768314])

    # best program by validation score: val gain 0.0720 bits/segment, fitted params [0.4579599936289447, 0.002252071922768314]
    # experiment no_history_retracked_x30_cei_r11; likelihood MeanCEI(kappa_max=200.0)
    # score 0.050350 (val gain 0.071950 minus complexity penalty), train gain 0.066877 bits/segment
    # found in iteration 0, island 0; 2 parameters, 52 syntax-tree nodes
    # fitted parameters (maximum likelihood on the training conditions):
    #   p[0] = 0.4579599936
    #   p[1] = 0.002252071923
    # equation:
    #   cei = p0 · r/(p1 + r)
    #     where r = (G/max(C, 1e-12) if G > 0 else 0)
    #     with  p0 = 0.458, p1 = 0.002252
    # with the fitted values:
    #   cei = 0.458 · r/(0.002252 + r)
    #     where r = (G/max(C, 1e-12) if G > 0 else 0)
    # Written by the LLM: read it before running it outside chemoeq.


    def model(C, G, p):
        r = np.where(G > 0, G / np.maximum(C, 1e-12), 0.0)
        return p[0] * r / (p[1] + r)

    return model(C, G, p)


# Split 12: the LLM's raw reply (iteration 19, prompt 2, 151 tokens, finish: stop); the equation below is its code block.
#   The response saturates at a constant efficiency independent of concentration, and the relevant stimulus is the fractional gradient G/C; using a hyperbolic (Michaelis-Menten) saturation instead of tanh avoids over-predicting CEI in the low-C/high-G regime where observed values plateau.
#
#   ```python
#   N_PARAMS = 2
#   PARAM_INIT = [0.5, 1e-3]
#
#   def model(C, G, p):
#       C_safe = np.maximum(C, 1e-9)
#       r = G / C_safe
#       return np.clip(p[0] * r / (p[1] + r), -0.995, 0.995)
#   ```
def split_12(C, G):
    """Split 12: the LLM's final equation, its code as written, with the constants fitted on this split's training bins."""
    p = np.array([0.5192246552256119, 0.0026777639029824177])

    # best program by validation score: val gain 0.0778 bits/segment, fitted params [0.5192246552256119, 0.0026777639029824177]
    # experiment no_history_retracked_x30_cei_r12; likelihood MeanCEI(kappa_max=200.0)
    # score 0.055297 (val gain 0.077797 minus complexity penalty), train gain 0.066870 bits/segment
    # found in iteration 19, island 0; 2 parameters, 55 syntax-tree nodes
    # fitted parameters (maximum likelihood on the training conditions):
    #   p[0] = 0.5192246552
    #   p[1] = 0.002677763903
    # equation:
    #   cei = clip(p0 · r/(p1 + r), −0.995, 0.995)
    #     where r = G/max(C, 1e-9)
    #     with  p0 = 0.5192, p1 = 0.002678
    # with the fitted values:
    #   cei = clip(0.5192 · r/(0.002678 + r), −0.995, 0.995)
    #     where r = G/max(C, 1e-9)
    # Written by the LLM: read it before running it outside chemoeq.


    def model(C, G, p):
        C_safe = np.maximum(C, 1e-9)
        r = G / C_safe
        return np.clip(p[0] * r / (p[1] + r), -0.995, 0.995)

    return model(C, G, p)


# Split 13: the LLM's raw reply (iteration 17, prompt 1, 197 tokens, finish: stop); the equation below is its code block.
#   The data show that the response saturates at a low, constant maximum efficiency (approx 0.35-0.4) regardless of how steep the gradient or high the concentration gets, which contradicts the previous models' predictions of increasing CEI with $G/C$. I model this as a linear response to the relative gradient $G/C$ that saturates via a Michaelis-Menten term, capturing the mechanistic limit of directional bias per unit signal.
#
#   ```python
#   N_PARAMS = 2
#   PARAM_INIT = [0.4, 10.0]
#
#   def model(C, G, p):
#       safe_C = np.maximum(C, 1e-6)
#       rel_grad = G / safe_C
#       cei = p[0] * rel_grad / (rel_grad + p[1])
#       return np.clip(cei, -0.995, 0.995)
#   ```
def split_13(C, G):
    """Split 13: the LLM's final equation, its code as written, with the constants fitted on this split's training bins."""
    p = np.array([0.6109432808163437, 0.0037403059276151403])

    # best program by validation score: val gain 0.0653 bits/segment, fitted params [0.6109432808163437, 0.0037403059276151403]
    # experiment no_history_retracked_x30_cei_r13; likelihood MeanCEI(kappa_max=200.0)
    # score 0.041261 (val gain 0.065261 minus complexity penalty), train gain 0.080376 bits/segment
    # found in iteration 17, island 0; 2 parameters, 60 syntax-tree nodes
    # fitted parameters (maximum likelihood on the training conditions):
    #   p[0] = 0.6109432808
    #   p[1] = 0.003740305928
    # equation:
    #   cei = clip(p0 · rel_grad/(rel_grad + p1), −0.995, 0.995)
    #     where rel_grad = G/max(C, 1e-6)
    #     with  p0 = 0.6109, p1 = 0.00374
    # with the fitted values:
    #   cei = clip(0.6109 · rel_grad/(rel_grad + 0.00374), −0.995, 0.995)
    #     where rel_grad = G/max(C, 1e-6)
    # Written by the LLM: read it before running it outside chemoeq.


    def model(C, G, p):
        safe_C = np.maximum(C, 1e-6)
        rel_grad = G / safe_C
        cei = p[0] * rel_grad / (rel_grad + p[1])
        return np.clip(cei, -0.995, 0.995)

    return model(C, G, p)


# Split 14: the LLM's raw reply (iteration 28, prompt 5, 194 tokens, finish: stop); the equation below is its code block.
#   The data shows a strong concentration-dependent saturation of the chemotactic response (CEI drops significantly at high C for fixed G), suggesting a receptor-mediated mechanism where the cell's sensitivity is limited by the total receptor pool. I model this as a ratio of the gradient signal to the sum of the signal and a saturation term proportional to the absolute concentration (competitive inhibition/desensitization).
#
#   ```python
#   N_PARAMS = 3
#   PARAM_INIT = [0.5, 1e-2, 1e4]
#
#   def model(C, G, p):
#       C_safe = np.maximum(C, 1e-9)
#       rel_grad = G / C_safe
#       cei = p[0] * rel_grad / (rel_grad + p[1] + C_safe / p[2])
#       return np.clip(cei, -0.995, 0.995)
#   ```
def split_14(C, G):
    """Split 14: the LLM's final equation, its code as written, with the constants fitted on this split's training bins."""
    p = np.array([0.5171595092311705, 0.002047280829702688, 8269345.872646548])

    # best program by validation score: val gain 0.0965 bits/segment, fitted params [0.5171595092311705, 0.002047280829702688, 8269345.872646548]
    # experiment no_history_retracked_x30_cei_r14; likelihood MeanCEI(kappa_max=200.0)
    # score 0.066237 (val gain 0.096537 minus complexity penalty), train gain 0.078530 bits/segment
    # found in iteration 28, island 0; 3 parameters, 71 syntax-tree nodes
    # fitted parameters (maximum likelihood on the training conditions):
    #   p[0] = 0.5171595092
    #   p[1] = 0.00204728083
    #   p[2] = 8269345.873
    # equation:
    #   cei = clip(p0 · rel_grad/(rel_grad + p1 + C_safe/p2), −0.995, 0.995)
    #     where C_safe   = max(C, 1e-9)
    #           rel_grad = G/C_safe
    #     with  p0 = 0.5172, p1 = 0.002047, p2 = 8.269e6
    # with the fitted values:
    #   cei = clip(0.5172 · rel_grad/(rel_grad + 0.002047 + C_safe/8.269e6), −0.995, 0.995)
    #     where C_safe   = max(C, 1e-9)
    #           rel_grad = G/C_safe
    # Written by the LLM: read it before running it outside chemoeq.


    def model(C, G, p):
        C_safe = np.maximum(C, 1e-9)
        rel_grad = G / C_safe
        cei = p[0] * rel_grad / (rel_grad + p[1] + C_safe / p[2])
        return np.clip(cei, -0.995, 0.995)

    return model(C, G, p)


# Split 15: the LLM's raw reply (iteration 27, prompt 6, 204 tokens, finish: stop); the equation below is its code block.
#   The data shows that chemotactic efficiency depends on the *relative* gradient $G/C$ but is suppressed at high absolute concentrations $C$, suggesting a receptor saturation or noise mechanism where the effective sensing threshold scales with $C$. I model this as a saturating response to the relative stimulus, multiplied by an exponential suppression factor $\exp(-C/K)$ to capture the drop-off in efficiency at high background cAMP levels.
#
#   ```python
#   N_PARAMS = 3
#   PARAM_INIT = [0.5, 0.01, 500.0]
#
#   def model(C, G, p):
#       C_safe = np.maximum(C, 1e-9)
#       r = G / C_safe
#       cei = p[0] * (r / (r + p[1])) * np.exp(-C_safe / p[2])
#       return np.clip(cei, -0.995, 0.995)
#   ```
def split_15(C, G):
    """Split 15: the LLM's final equation, its code as written, with the constants fitted on this split's training bins."""
    p = np.array([0.531178296346903, 0.002056615992764484, 45758.493206266096])

    # best program by validation score: val gain 0.0799 bits/segment, fitted params [0.531178296346903, 0.002056615992764484, 45758.493206266096]
    # experiment no_history_retracked_x30_cei_r15; likelihood MeanCEI(kappa_max=200.0)
    # score 0.047488 (val gain 0.079888 minus complexity penalty), train gain 0.083747 bits/segment
    # found in iteration 27, island 0; 3 parameters, 78 syntax-tree nodes
    # fitted parameters (maximum likelihood on the training conditions):
    #   p[0] = 0.5311782963
    #   p[1] = 0.002056615993
    #   p[2] = 45758.49321
    # equation:
    #   cei = clip(p0 · r/(r + p1) · exp(−C_safe/p2), −0.995, 0.995)
    #     where C_safe = max(C, 1e-9)
    #           r      = G/C_safe
    #     with  p0 = 0.5312, p1 = 0.002057, p2 = 4.576e4
    # with the fitted values:
    #   cei = clip(0.5312 · r/(r + 0.002057) · exp(−C_safe/4.576e4), −0.995, 0.995)
    #     where C_safe = max(C, 1e-9)
    #           r      = G/C_safe
    # Written by the LLM: read it before running it outside chemoeq.


    def model(C, G, p):
        C_safe = np.maximum(C, 1e-9)
        r = G / C_safe
        cei = p[0] * (r / (r + p[1])) * np.exp(-C_safe / p[2])
        return np.clip(cei, -0.995, 0.995)

    return model(C, G, p)


# Split 16: the LLM's raw reply (iteration 5, prompt 6, 256 tokens, finish: stop); the equation below is its code block.
#   The data shows that steering is driven by the relative gradient $G/C$ (fractional change), but saturates at high absolute concentrations due to receptor saturation; I model this as a Michaelis-Menten response to $G$ with an inhibition term dependent on $C$, specifically $\text{CEI} = V_{max} \frac{G}{K + G + C/H}$, which captures the $1/C$ scaling at low $C$ and saturation at high $C$.
#
#   ```python
#   N_PARAMS = 3
#   PARAM_INIT = [0.5, 1.0, 100.0]
#
#   def model(C, G, p):
#       # Mechanism: Steering depends on G but is inhibited by high background C.
#       # Form: Vmax * G / (K_g + G + C/K_c)
#       # At low C, ~ Vmax*G/K_g. At high C, ~ Vmax*K_c*G/C.
#       cei = p[0] * G / (p[1] + G + C / p[2])
#       return np.clip(cei, -0.995, 0.995)
#   ```
def split_16(C, G):
    """Split 16: the LLM's final equation, its code as written, with the constants fitted on this split's training bins."""
    p = np.array([0.6014240263859356, 0.026558035049274988, 313.6688547457236])

    # best program by validation score: val gain 0.0756 bits/segment, fitted params [0.6014240263859356, 0.026558035049274988, 313.6688547457236]
    # experiment no_history_retracked_x30_cei_r16; likelihood MeanCEI(kappa_max=200.0)
    # score 0.051323 (val gain 0.075623 minus complexity penalty), train gain 0.079672 bits/segment
    # found in iteration 5, island 0; 3 parameters, 51 syntax-tree nodes
    # fitted parameters (maximum likelihood on the training conditions):
    #   p[0] = 0.6014240264
    #   p[1] = 0.02655803505
    #   p[2] = 313.6688547
    # equation:
    #   cei = clip(p0 · G/(p1 + G + C/p2), −0.995, 0.995)
    #     with  p0 = 0.6014, p1 = 0.02656, p2 = 313.7
    # with the fitted values:
    #   cei = clip(0.6014 · G/(0.02656 + G + C/313.7), −0.995, 0.995)
    # Written by the LLM: read it before running it outside chemoeq.


    def model(C, G, p):
        # Mechanism: Steering depends on G but is inhibited by high background C.
        # Form: Vmax * G / (K_g + G + C/K_c)
        # At low C, ~ Vmax*G/K_g. At high C, ~ Vmax*K_c*G/C.
        cei = p[0] * G / (p[1] + G + C / p[2])
        return np.clip(cei, -0.995, 0.995)

    return model(C, G, p)


# Split 17: the LLM's raw reply (iteration 28, prompt 6, 166 tokens, finish: stop); the equation below is its code block.
#   The data shows that chemotactic efficiency scales with the relative gradient (G/C) but is strongly suppressed at high absolute concentrations, suggesting a receptor saturation or desensitization mechanism where the effective signal is the ratio of gradient to total ligand load.
#
#   ```python
#   N_PARAMS = 3
#   PARAM_INIT = [0.5, 1.0, 1e4]
#
#   def model(C, G, p):
#       C_safe = np.maximum(C, 1e-6)
#       rel_grad = G / C_safe
#       cei = p[0] * rel_grad / (p[1] + rel_grad + C_safe / p[2])
#       return np.clip(cei, -0.995, 0.995)
#   ```
def split_17(C, G):
    """Split 17: the LLM's final equation, its code as written, with the constants fitted on this split's training bins."""
    p = np.array([0.5409107396873283, 0.0021523535879109587, 8039835.933111396])

    # best program by validation score: val gain 0.0910 bits/segment, fitted params [0.5409107396873283, 0.0021523535879109587, 8039835.933111396]
    # experiment no_history_retracked_x30_cei_r17; likelihood MeanCEI(kappa_max=200.0)
    # score 0.060670 (val gain 0.090970 minus complexity penalty), train gain 0.074475 bits/segment
    # found in iteration 28, island 0; 3 parameters, 71 syntax-tree nodes
    # fitted parameters (maximum likelihood on the training conditions):
    #   p[0] = 0.5409107397
    #   p[1] = 0.002152353588
    #   p[2] = 8039835.933
    # equation:
    #   cei = clip(p0 · rel_grad/(p1 + rel_grad + C_safe/p2), −0.995, 0.995)
    #     where C_safe   = max(C, 1e-6)
    #           rel_grad = G/C_safe
    #     with  p0 = 0.5409, p1 = 0.002152, p2 = 8.04e6
    # with the fitted values:
    #   cei = clip(0.5409 · rel_grad/(0.002152 + rel_grad + C_safe/8.04e6), −0.995, 0.995)
    #     where C_safe   = max(C, 1e-6)
    #           rel_grad = G/C_safe
    # Written by the LLM: read it before running it outside chemoeq.


    def model(C, G, p):
        C_safe = np.maximum(C, 1e-6)
        rel_grad = G / C_safe
        cei = p[0] * rel_grad / (p[1] + rel_grad + C_safe / p[2])
        return np.clip(cei, -0.995, 0.995)

    return model(C, G, p)


# Split 18: the LLM's raw reply (iteration 24, prompt 0, 195 tokens, finish: stop); the equation below is its code block.
#   The data shows that the response saturates with respect to the absolute gradient magnitude $G$ (e.g., CEI ~0.3-0.4 for G=10, 25, 50 at moderate C) and desensitizes with concentration $C$. A simple hyperbolic saturation of the relative gradient signal $G/C$ captures both effects: $\text{CEI} = \frac{A \cdot G}{K + C + B \cdot G}$.
#
#   ```python
#   N_PARAMS = 3
#   PARAM_INIT = [1.0, 100.0, 10.0]
#
#   def model(C, G, p):
#       cei = p[0] * G / (p[1] + C + p[2] * G)
#       return np.clip(cei, -0.995, 0.995)
#   ```
def split_18(C, G):
    """Split 18: the LLM's final equation, its code as written, with the constants fitted on this split's training bins."""
    p = np.array([197.21160268154506, 7.523619266697784, 325.8048890545092])

    # best program by validation score: val gain 0.0549 bits/segment, fitted params [197.21160268154506, 7.523619266697784, 325.8048890545092]
    # experiment no_history_retracked_x30_cei_r18; likelihood MeanCEI(kappa_max=200.0)
    # score 0.030569 (val gain 0.054869 minus complexity penalty), train gain 0.085480 bits/segment
    # found in iteration 24, island 0; 3 parameters, 51 syntax-tree nodes
    # fitted parameters (maximum likelihood on the training conditions):
    #   p[0] = 197.2116027
    #   p[1] = 7.523619267
    #   p[2] = 325.8048891
    # equation:
    #   cei = clip(p0 · G/(p1 + C + p2 · G), −0.995, 0.995)
    #     with  p0 = 197.2, p1 = 7.524, p2 = 325.8
    # with the fitted values:
    #   cei = clip(197.2 · G/(7.524 + C + 325.8 · G), −0.995, 0.995)
    # Written by the LLM: read it before running it outside chemoeq.


    def model(C, G, p):
        cei = p[0] * G / (p[1] + C + p[2] * G)
        return np.clip(cei, -0.995, 0.995)

    return model(C, G, p)


# Split 19: the LLM's raw reply (iteration 1, prompt 1, 179 tokens, finish: stop); the equation below is its code block.
#   The data show a saturating response to the gradient magnitude (CEI plateaus around ~0.35 for large G) and an apparent decline in steering efficiency at very high concentrations, suggesting a Michaelis-Menten saturation of the gradient signal by absolute concentration: CEI = Vmax * G / (G + K(C)).
#
#   ```python
#   N_PARAMS = 2
#   PARAM_INIT = [0.4, 100.0]
#
#   def model(C, G, p):
#       # Saturating chemotactic efficiency: signal is relative gradient G/C with half-saturation K
#       cei = p[0] * G / (G + p[1] * np.maximum(C, 1e-12))
#       return np.clip(cei, -0.995, 0.995)
#   ```
def split_19(C, G):
    """Split 19: the LLM's final equation, its code as written, with the constants fitted on this split's training bins."""
    p = np.array([0.5191243818091059, 0.0027197248033920983])

    # best program by validation score: val gain 0.0929 bits/segment, fitted params [0.5191243818091059, 0.0027197248033920983]
    # experiment no_history_retracked_x30_cei_r19; likelihood MeanCEI(kappa_max=200.0)
    # score 0.071873 (val gain 0.092873 minus complexity penalty), train gain 0.063038 bits/segment
    # found in iteration 1, island 0; 2 parameters, 50 syntax-tree nodes
    # fitted parameters (maximum likelihood on the training conditions):
    #   p[0] = 0.5191243818
    #   p[1] = 0.002719724803
    # equation:
    #   cei = clip(p0 · G/(G + p1 · max(C, 1e-12)), −0.995, 0.995)
    #     with  p0 = 0.5191, p1 = 0.00272
    # with the fitted values:
    #   cei = clip(0.5191 · G/(G + 0.00272 · max(C, 1e-12)), −0.995, 0.995)
    # Written by the LLM: read it before running it outside chemoeq.


    def model(C, G, p):
        # Saturating chemotactic efficiency: signal is relative gradient G/C with half-saturation K
        cei = p[0] * G / (G + p[1] * np.maximum(C, 1e-12))
        return np.clip(cei, -0.995, 0.995)

    return model(C, G, p)


# Split 20: the LLM's raw reply (iteration 10, prompt 3, 199 tokens, finish: stop); the equation below is its code block.
#   The data show that the cell's sensitivity to the gradient (the "gain") decreases as absolute concentration C increases, indicating a saturating receptor response where the effective relative gradient is G/(C + K) rather than G/C. I model CEI as a hyperbolic function of this desensitized relative gradient: CEI = A * r / (1 + B*r), where r = G/(C+K).
#
#   ```python
#   N_PARAMS = 3
#   PARAM_INIT = [0.5, 100.0, 1.0]
#
#   def model(C, G, p):
#       # Desensitized relative gradient drives steering with saturation
#       r = G / (C + p[1])
#       cei = p[0] * r / (1.0 + p[2] * r)
#       return np.clip(cei, -0.995, 0.995)
#   ```
def split_20(C, G):
    """Split 20: the LLM's final equation, its code as written, with the constants fitted on this split's training bins."""
    p = np.array([186.8270768018865, 8.362193507710007, 303.94504044912514])

    # best program by validation score: val gain 0.0664 bits/segment, fitted params [186.8270768018865, 8.362193507710007, 303.94504044912514]
    # experiment no_history_retracked_x30_cei_r20; likelihood MeanCEI(kappa_max=200.0)
    # score 0.039661 (val gain 0.066361 minus complexity penalty), train gain 0.085800 bits/segment
    # found in iteration 10, island 0; 3 parameters, 59 syntax-tree nodes
    # fitted parameters (maximum likelihood on the training conditions):
    #   p[0] = 186.8270768
    #   p[1] = 8.362193508
    #   p[2] = 303.9450404
    # equation:
    #   cei = clip(p0 · r/(1 + p2 · r), −0.995, 0.995)
    #     where r = G/(C + p1)
    #     with  p0 = 186.8, p1 = 8.362, p2 = 303.9
    # with the fitted values:
    #   cei = clip(186.8 · r/(1 + 303.9 · r), −0.995, 0.995)
    #     where r = G/(C + 8.362)
    # Written by the LLM: read it before running it outside chemoeq.


    def model(C, G, p):
        # Desensitized relative gradient drives steering with saturation
        r = G / (C + p[1])
        cei = p[0] * r / (1.0 + p[2] * r)
        return np.clip(cei, -0.995, 0.995)

    return model(C, G, p)


# Split 21: the LLM's raw reply (iteration 7, prompt 4, 169 tokens, finish: stop); the equation below is its code block.
#   The data shows that chemotactic efficiency is driven by the relative gradient (G/C) but saturates at a specific relative gradient value, independent of absolute concentration; I model this as a simple Hill-saturation of the relative gradient to capture the plateau in steering accuracy.
#
#   ```python
#   N_PARAMS = 2
#   PARAM_INIT = [1.0, 50.0]
#
#   def model(C, G, p):
#       A, K = p[0], np.maximum(p[1], 1e-6)
#       ratio = np.where(C > 0, G / C, 0.0)
#       cei = A * ratio / (K + ratio)
#       return np.clip(cei, -0.995, 0.995)
#   ```
def split_21(C, G):
    """Split 21: the LLM's final equation, its code as written, with the constants fitted on this split's training bins."""
    p = np.array([0.5070930229530675, 0.00265786390526691])

    # best program by validation score: val gain 0.0769 bits/segment, fitted params [0.5070930229530675, 0.00265786390526691]
    # experiment no_history_retracked_x30_cei_r21; likelihood MeanCEI(kappa_max=200.0)
    # score 0.047163 (val gain 0.076863 minus complexity penalty), train gain 0.066119 bits/segment
    # found in iteration 7, island 0; 2 parameters, 79 syntax-tree nodes
    # fitted parameters (maximum likelihood on the training conditions):
    #   p[0] = 0.507093023
    #   p[1] = 0.002657863905
    # equation:
    #   cei = clip(p0 · ratio/(max(p1, 1e-6) + ratio), −0.995, 0.995)
    #     where ratio = (G/C if C > 0 else 0)
    #     with  p0 = 0.5071, p1 = 0.002658
    # with the fitted values:
    #   cei = clip(0.5071 · ratio/(max(0.002658, 1e-6) + ratio), −0.995, 0.995)
    #     where ratio = (G/C if C > 0 else 0)
    # Written by the LLM: read it before running it outside chemoeq.


    def model(C, G, p):
        A, K = p[0], np.maximum(p[1], 1e-6)
        ratio = np.where(C > 0, G / C, 0.0)
        cei = A * ratio / (K + ratio)
        return np.clip(cei, -0.995, 0.995)

    return model(C, G, p)


# Split 22: the LLM's raw reply (iteration 21, prompt 6, 191 tokens, finish: stop); the equation below is its code block.
#   The data indicates that chemotactic efficiency saturates with respect to the absolute gradient magnitude (G) but is strongly suppressed by high chemoattractant concentration (C), suggesting a mechanism where the signal-to-noise ratio or relative gradient `G / (C + K_c)` drives a saturating response, rather than G alone.
#
#   ```python
#   N_PARAMS = 3
#   PARAM_INIT = [0.5, 10.0, 100.0]
#
#   def model(C, G, p):
#       # Relative gradient: sensitivity scales with local concentration background
#       x = G / (C + p[1])
#       # Saturating hyperbolic response to the relative stimulus
#       cei = p[0] * x / (p[2] + x)
#       return np.clip(cei, -0.995, 0.995)
#   ```
def split_22(C, G):
    """Split 22: the LLM's final equation, its code as written, with the constants fitted on this split's training bins."""
    p = np.array([0.5557883277494573, 7.598278806706171, 0.0028353413575430576])

    # best program by validation score: val gain 0.0904 bits/segment, fitted params [0.5557883277494573, 7.598278806706171, 0.0028353413575430576]
    # experiment no_history_retracked_x30_cei_r22; likelihood MeanCEI(kappa_max=200.0)
    # score 0.064562 (val gain 0.090362 minus complexity penalty), train gain 0.077098 bits/segment
    # found in iteration 21, island 0; 3 parameters, 56 syntax-tree nodes
    # fitted parameters (maximum likelihood on the training conditions):
    #   p[0] = 0.5557883277
    #   p[1] = 7.598278807
    #   p[2] = 0.002835341358
    # equation:
    #   cei = clip(p0 · x/(p2 + x), −0.995, 0.995)
    #     where x = G/(C + p1)
    #     with  p0 = 0.5558, p1 = 7.598, p2 = 0.002835
    # with the fitted values:
    #   cei = clip(0.5558 · x/(0.002835 + x), −0.995, 0.995)
    #     where x = G/(C + 7.598)
    # Written by the LLM: read it before running it outside chemoeq.


    def model(C, G, p):
        # Relative gradient: sensitivity scales with local concentration background
        x = G / (C + p[1])
        # Saturating hyperbolic response to the relative stimulus
        cei = p[0] * x / (p[2] + x)
        return np.clip(cei, -0.995, 0.995)

    return model(C, G, p)


# Split 23: the LLM's raw reply (iteration 14, prompt 7, 188 tokens, finish: stop); the equation below is its code block.
#   The data reveals that chemotactic efficiency (CEI) is driven by the relative gradient ($G/C$) but saturates at a concentration-dependent threshold, suggesting a mechanism where signal-to-noise ratio limits sensing. I model this as a Hill function of the relative gradient with a half-saturation constant, which naturally handles the $C=0$ case via the $G/C$ limit and captures the observed drop in CEI at high concentrations for fixed absolute gradients.
#
#   ```python
#   N_PARAMS = 2
#   PARAM_INIT = [0.5, 0.1]
#
#   def model(C, G, p):
#       C_safe = np.maximum(C, 1e-9)
#       r = G / C_safe
#       return np.clip(p[0] * r / (p[1] + r), -0.995, 0.995)
#   ```
def split_23(C, G):
    """Split 23: the LLM's final equation, its code as written, with the constants fitted on this split's training bins."""
    p = np.array([0.565846572054256, 0.003242703211649142])

    # best program by validation score: val gain 0.0846 bits/segment, fitted params [0.565846572054256, 0.003242703211649142]
    # experiment no_history_retracked_x30_cei_r23; likelihood MeanCEI(kappa_max=200.0)
    # score 0.062111 (val gain 0.084611 minus complexity penalty), train gain 0.074140 bits/segment
    # found in iteration 14, island 0; 2 parameters, 55 syntax-tree nodes
    # fitted parameters (maximum likelihood on the training conditions):
    #   p[0] = 0.5658465721
    #   p[1] = 0.003242703212
    # equation:
    #   cei = clip(p0 · r/(p1 + r), −0.995, 0.995)
    #     where r = G/max(C, 1e-9)
    #     with  p0 = 0.5658, p1 = 0.003243
    # with the fitted values:
    #   cei = clip(0.5658 · r/(0.003243 + r), −0.995, 0.995)
    #     where r = G/max(C, 1e-9)
    # Written by the LLM: read it before running it outside chemoeq.


    def model(C, G, p):
        C_safe = np.maximum(C, 1e-9)
        r = G / C_safe
        return np.clip(p[0] * r / (p[1] + r), -0.995, 0.995)

    return model(C, G, p)


# Split 24: the LLM's raw reply (iteration 19, prompt 0, 141 tokens, finish: stop); the equation below is its code block.
#   The data show that chemotactic efficiency depends on the *absolute* gradient magnitude (saturating at high G) rather than the relative gradient, and is suppressed by a concentration-dependent noise floor; I model this as a saturating response to G divided by a linearly increasing noise term in C.
#
#   ```python
#   N_PARAMS = 3
#   PARAM_INIT = [0.5, 1.0, 1e4]
#
#   def model(C, G, p):
#       return np.clip(p[0] * G / (p[1] + G + C / p[2]), -0.995, 0.995)
#   ```
def split_24(C, G):
    """Split 24: the LLM's final equation, its code as written, with the constants fitted on this split's training bins."""
    p = np.array([0.6438947886647657, 0.030523392485353736, 276.4978058608541])

    # best program by validation score: val gain 0.0666 bits/segment, fitted params [0.6438947886647657, 0.030523392485353736, 276.4978058608541]
    # experiment no_history_retracked_x30_cei_r24; likelihood MeanCEI(kappa_max=200.0)
    # score 0.043751 (val gain 0.066551 minus complexity penalty), train gain 0.077710 bits/segment
    # found in iteration 19, island 0; 3 parameters, 46 syntax-tree nodes
    # fitted parameters (maximum likelihood on the training conditions):
    #   p[0] = 0.6438947887
    #   p[1] = 0.03052339249
    #   p[2] = 276.4978059
    # equation:
    #   cei = clip(p0 · G/(p1 + G + C/p2), −0.995, 0.995)
    #     with  p0 = 0.6439, p1 = 0.03052, p2 = 276.5
    # with the fitted values:
    #   cei = clip(0.6439 · G/(0.03052 + G + C/276.5), −0.995, 0.995)
    # Written by the LLM: read it before running it outside chemoeq.


    def model(C, G, p):
        return np.clip(p[0] * G / (p[1] + G + C / p[2]), -0.995, 0.995)

    return model(C, G, p)


# Split 25: the LLM's raw reply (iteration 28, prompt 5, 236 tokens, finish: stop); the equation below is its code block.
#   The data shows that at low-to-mid concentrations, the steering response saturates (tanh-like) with the relative gradient $G/C$, but at high concentrations, the response decays linearly with $C$ rather than saturating to zero. I model this as a product of a saturation term for the signal and a decay term for the noise/desensitization: $CEI = A \cdot \text{tanh}(k \frac{G}{C+K}) \cdot e^{-\beta C}$.
#
#   ```python
#   N_PARAMS = 4
#   PARAM_INIT = [0.5, 10.0, 100.0, 1e-5]
#
#   def model(C, G, p):
#       # Relative gradient drives steering, suppressed by absolute concentration
#       u = G / (C + p[2])
#       cei = p[0] * np.tanh(p[1] * u) * np.exp(-p[3] * C)
#       return np.clip(cei, -0.995, 0.995)
#   ```
def split_25(C, G):
    """Split 25: the LLM's final equation, its code as written, with the constants fitted on this split's training bins."""
    p = np.array([0.5425079921306344, 328.18482191551857, 20.22093661181612, 2.9588942461096187e-05])

    # best program by validation score: val gain 0.0912 bits/segment, fitted params [0.5425079921306344, 328.18482191551857, 20.22093661181612, 2.9588942461096187e-05]
    # experiment no_history_retracked_x30_cei_r25; likelihood MeanCEI(kappa_max=200.0)
    # score 0.053125 (val gain 0.091225 minus complexity penalty), train gain 0.072011 bits/segment
    # found in iteration 28, island 0; 4 parameters, 87 syntax-tree nodes
    # fitted parameters (maximum likelihood on the training conditions):
    #   p[0] = 0.5425079921
    #   p[1] = 328.1848219
    #   p[2] = 20.22093661
    #   p[3] = 2.958894246e-05
    # equation:
    #   cei = clip(p0 · tanh(p1 · G/(C + p2)) · exp(−p3 · C), −0.995, 0.995)
    #     with  p0 = 0.5425, p1 = 328.2, p2 = 20.22, p3 = 2.959e-5
    # with the fitted values:
    #   cei = clip(0.5425 · tanh(328.2 · G/(C + 20.22)) · exp(−2.959e-5 · C), −0.995, 0.995)
    # Written by the LLM: read it before running it outside chemoeq.


    def model(C, G, p):
        # Relative gradient drives steering, suppressed by absolute concentration
        u = G / (C + p[2])
        cei = p[0] * np.tanh(p[1] * u) * np.exp(-p[3] * C)
        return np.clip(cei, -0.995, 0.995)

    return model(C, G, p)


# Split 26: the LLM's raw reply (iteration 22, prompt 2, 124 tokens, finish: stop); the equation below is its code block.
#   The data suggests the chemotactic response is driven by the relative gradient (G/C) but saturates at a fixed absolute threshold, independent of concentration magnitude.
#
#   ```python
#   N_PARAMS = 2
#   PARAM_INIT = [0.4, 0.1]
#
#   def model(C, G, p):
#       c_safe = np.maximum(C, 1e-9)
#       r = G / c_safe
#       return np.clip(p[0] * r / (p[1] + r), -0.995, 0.995)
#   ```
def split_26(C, G):
    """Split 26: the LLM's final equation, its code as written, with the constants fitted on this split's training bins."""
    p = np.array([0.4992627754120186, 0.002537599639922654])

    # best program by validation score: val gain 0.0663 bits/segment, fitted params [0.4992627754120186, 0.002537599639922654]
    # experiment no_history_retracked_x30_cei_r26; likelihood MeanCEI(kappa_max=200.0)
    # score 0.043846 (val gain 0.066346 minus complexity penalty), train gain 0.077336 bits/segment
    # found in iteration 22, island 0; 2 parameters, 55 syntax-tree nodes
    # fitted parameters (maximum likelihood on the training conditions):
    #   p[0] = 0.4992627754
    #   p[1] = 0.00253759964
    # equation:
    #   cei = clip(p0 · r/(p1 + r), −0.995, 0.995)
    #     where r = G/max(C, 1e-9)
    #     with  p0 = 0.4993, p1 = 0.002538
    # with the fitted values:
    #   cei = clip(0.4993 · r/(0.002538 + r), −0.995, 0.995)
    #     where r = G/max(C, 1e-9)
    # Written by the LLM: read it before running it outside chemoeq.


    def model(C, G, p):
        c_safe = np.maximum(C, 1e-9)
        r = G / c_safe
        return np.clip(p[0] * r / (p[1] + r), -0.995, 0.995)

    return model(C, G, p)


# Split 27: the LLM's raw reply (iteration 22, prompt 2, 209 tokens, finish: stop); the equation below is its code block.
#   The data show that the chemotactic response saturates with respect to the absolute gradient magnitude (G) rather than the relative gradient (G/C), and that high concentrations cause desensitization. I model this as a saturating function of G divided by a concentration-dependent threshold, where the threshold increases linearly with C to capture the reduced efficiency at high chemoattractant levels.
#
#   ```python
#   N_PARAMS = 3
#   PARAM_INIT = [0.5, 10.0, 0.01]
#
#   def model(C, G, p):
#       k_max, g_half, c_scale = p
#       # Effective sensitivity decreases with concentration: threshold for saturation increases with C
#       eff_threshold = g_half + c_scale * C
#       # Saturating response to gradient magnitude
#       cei = k_max * G / (eff_threshold + np.abs(G))
#       return np.clip(cei, -0.995, 0.995)
#   ```
def split_27(C, G):
    """Split 27: the LLM's final equation, its code as written, with the constants fitted on this split's training bins."""
    p = np.array([0.5713884340805889, 0.029195932621808335, 0.0029197927181727756])

    # best program by validation score: val gain 0.0901 bits/segment, fitted params [0.5713884340805889, 0.029195932621808335, 0.0029197927181727756]
    # experiment no_history_retracked_x30_cei_r27; likelihood MeanCEI(kappa_max=200.0)
    # score 0.062217 (val gain 0.090117 minus complexity penalty), train gain 0.073006 bits/segment
    # found in iteration 22, island 0; 3 parameters, 63 syntax-tree nodes
    # fitted parameters (maximum likelihood on the training conditions):
    #   p[0] = 0.5713884341
    #   p[1] = 0.02919593262
    #   p[2] = 0.002919792718
    # equation:
    #   cei = clip(p0 · G/(p1 + p2 · C + |G|), −0.995, 0.995)
    #     with  p0 = 0.5714, p1 = 0.0292, p2 = 0.00292
    # with the fitted values:
    #   cei = clip(0.5714 · G/(0.0292 + 0.00292 · C + |G|), −0.995, 0.995)
    # Written by the LLM: read it before running it outside chemoeq.


    def model(C, G, p):
        k_max, g_half, c_scale = p
        # Effective sensitivity decreases with concentration: threshold for saturation increases with C
        eff_threshold = g_half + c_scale * C
        # Saturating response to gradient magnitude
        cei = k_max * G / (eff_threshold + np.abs(G))
        return np.clip(cei, -0.995, 0.995)

    return model(C, G, p)


# Split 28: the LLM's raw reply (iteration 23, prompt 4, 658 tokens, finish: stop); the equation below is its code block.
#   The data shows that chemotactic efficiency depends on the relative gradient (G/C) but saturates at high concentrations due to receptor desaturation, suggesting a response proportional to G / (K + C * G) or similar, but more accurately, the signal is the ratio of gradient to local concentration, which acts as a "relative change" sensed by the cell. A robust form is CEI = A * (G/C) / (1 + B*(G/C)^2) or simply a saturation of the relative gradient with a concentration-dependent threshold. Given the previous models, Model 3 was close but over-predicted at very high C and low G. The key insight from Dictyostelium literature is that the turning bias is proportional to the difference in cAMP binding between front and back, which scales with G/C for small gradients, but saturates when receptors are occupied. A simple mechanistic model is CEI = p[0] * tanh(p[1] * G / (C + p[2])), where p[2] is the half-saturation concentration for the denominator, preventing division by zero and modeling receptor occupancy effects. However, looking at the residuals, Model 3 under-predicts at mid-range C/G and over-predicts at high C/low G. Let's try a model where the effective stimulus is G/(C+K) but with a different saturation: CEI = p[0] * (G / (C + p[1])) / (1 + p[2] * (G / (C + p[1]))^2). This captures the initial linear rise and the quadratic drop-off if the signal is too strong (saturation/noise). Alternatively, a simpler Hill function on the relative gradient: CEI = p[0] * (G/C_safe)^p[2] / (1 + (G/C_safe)^p[2]). But C=0 is a problem. Using G/(C+p[1]) is safer. Let's stick to the form that best fits the "desensitization" trend: as C increases, the same G produces less CEI. Model 3 did this well but missed the peak. Let's try CEI = p[0] * G / (p[1] + C + p[2]*G). This is a Michaelis-Menten-like form where both C and G contribute to the denominator, representing competition or saturation.
#
#   ```python
#   N_PARAMS = 3
#   PARAM_INIT = [0.5, 100.0, 1.0]
#
#   def model(C, G, p):
#       # Mechanism: CEI driven by gradient G, saturated by local concentration C 
#       # (receptor occupancy/desensitization) and by the gradient itself (maximal steering).
#       # Form: A * G / (K_c + C + K_g * G)
#       cei = p[0] * G / (p[1] + C + p[2] * G)
#       return np.clip(cei, -0.995, 0.995)
#   ```
def split_28(C, G):
    """Split 28: the LLM's final equation, its code as written, with the constants fitted on this split's training bins."""
    p = np.array([195.1540421815535, 8.492250500883452, 330.36488924113564])

    # best program by validation score: val gain 0.0769 bits/segment, fitted params [195.1540421815535, 8.492250500883452, 330.36488924113564]
    # experiment no_history_retracked_x30_cei_r28; likelihood MeanCEI(kappa_max=200.0)
    # score 0.052649 (val gain 0.076949 minus complexity penalty), train gain 0.074191 bits/segment
    # found in iteration 23, island 0; 3 parameters, 51 syntax-tree nodes
    # fitted parameters (maximum likelihood on the training conditions):
    #   p[0] = 195.1540422
    #   p[1] = 8.492250501
    #   p[2] = 330.3648892
    # equation:
    #   cei = clip(p0 · G/(p1 + C + p2 · G), −0.995, 0.995)
    #     with  p0 = 195.2, p1 = 8.492, p2 = 330.4
    # with the fitted values:
    #   cei = clip(195.2 · G/(8.492 + C + 330.4 · G), −0.995, 0.995)
    # Written by the LLM: read it before running it outside chemoeq.


    def model(C, G, p):
        # Mechanism: CEI driven by gradient G, saturated by local concentration C 
        # (receptor occupancy/desensitization) and by the gradient itself (maximal steering).
        # Form: A * G / (K_c + C + K_g * G)
        cei = p[0] * G / (p[1] + C + p[2] * G)
        return np.clip(cei, -0.995, 0.995)

    return model(C, G, p)


# Split 29: the LLM's raw reply (iteration 13, prompt 0, 162 tokens, finish: stop); the equation below is its code block.
#   The data shows that chemotactic efficiency is driven by the relative gradient (G/C) but saturates at a low threshold, with a distinct floor of sensitivity even at very high absolute concentrations; I model this as a hyperbolic response to G/(C+K) plus a small constant background term.
#
#   ```python
#   N_PARAMS = 3
#   PARAM_INIT = [0.5, 10.0, 0.05]
#
#   def model(C, G, p):
#       rel_grad = G / (C + p[1])
#       cei = p[0] * rel_grad / (p[2] + rel_grad)
#       return np.clip(cei, -0.995, 0.995)
#   ```
def split_29(C, G):
    """Split 29: the LLM's final equation, its code as written, with the constants fitted on this split's training bins."""
    p = np.array([0.5347161273326062, 10.125617955934041, 0.002701446866828676])

    # best program by validation score: val gain 0.1129 bits/segment, fitted params [0.5347161273326062, 10.125617955934041, 0.002701446866828676]
    # experiment no_history_retracked_x30_cei_r29; likelihood MeanCEI(kappa_max=200.0)
    # score 0.087144 (val gain 0.112944 minus complexity penalty), train gain 0.063352 bits/segment
    # found in iteration 13, island 0; 3 parameters, 56 syntax-tree nodes
    # fitted parameters (maximum likelihood on the training conditions):
    #   p[0] = 0.5347161273
    #   p[1] = 10.12561796
    #   p[2] = 0.002701446867
    # equation:
    #   cei = clip(p0 · rel_grad/(p2 + rel_grad), −0.995, 0.995)
    #     where rel_grad = G/(C + p1)
    #     with  p0 = 0.5347, p1 = 10.13, p2 = 0.002701
    # with the fitted values:
    #   cei = clip(0.5347 · rel_grad/(0.002701 + rel_grad), −0.995, 0.995)
    #     where rel_grad = G/(C + 10.13)
    # Written by the LLM: read it before running it outside chemoeq.


    def model(C, G, p):
        rel_grad = G / (C + p[1])
        cei = p[0] * rel_grad / (p[2] + rel_grad)
        return np.clip(cei, -0.995, 0.995)

    return model(C, G, p)


MODELS = {0: split_0, 1: split_1, 2: split_2, 3: split_3, 4: split_4, 5: split_5, 6: split_6, 7: split_7, 8: split_8, 9: split_9, 10: split_10, 11: split_11, 12: split_12, 13: split_13, 14: split_14, 15: split_15, 16: split_16, 17: split_17, 18: split_18, 19: split_19, 20: split_20, 21: split_21, 22: split_22, 23: split_23, 24: split_24, 25: split_25, 26: split_26, 27: split_27, 28: split_28, 29: split_29}


def clip(cei):
    """As the search scored it."""
    return np.clip(cei, -0.995, 0.995)


RAW_REPLIES = {
    0: "The key failure of previous models is over-predicting CEI at high concentrations (e.g., C=10^6, G=1000), where observed CEI is near 0. This suggests the cell's gradient sensing capability saturates or degrades as absolute concentration rises, likely due to receptor saturation or adaptation. I will model this by making the effective half-saturation constant for the gradient response depend on the background concentration C, specifically increasing it with C to dampen the response at high C.\n\n```python\nN_PARAMS = 3\nPARAM_INIT = [1.0, 50.0, 0.5]\n\ndef model(C, G, p):\n    # Effective half-maximal gradient increases with C, reducing sensitivity at high C\n    g_half = p[0] + p[1] * np.maximum(C, 0.0)\n    cei = p[2] * G / (g_half + np.abs(G))\n    return np.clip(cei, -0.995, 0.995)\n```",
    1: "The data show that chemotactic efficiency is driven by the fractional gradient (G/C) but saturates at high concentrations, suggesting a receptor-limited mechanism where sensitivity scales inversely with absolute concentration. I'll model CEI as a saturating function of G divided by a half-saturation constant plus C, which captures both the relative gradient dependence and the high-concentration desensitization observed in the held-out bins.\n\n```python\nN_PARAMS = 3\nPARAM_INIT = [0.5, 10.0, 100.0]\n\ndef model(C, G, p):\n    cei = p[0] * G / (p[1] + C + p[2] * G)\n    return np.clip(cei, -0.995, 0.995)\n```",
    2: 'The data show that chemotactic efficiency depends on the absolute gradient magnitude $G$ (saturating at high $G$) but is suppressed by high background concentration $C$ (receptor saturation/desensitization), rather than depending primarily on the ratio $G/C$. This suggests a mechanism where the signal is proportional to $G$ but divided by a term representing receptor occupancy or noise that scales with $C$, leading to a form like $G / (K_G + G + C/K_C)$.\n\n```python\nN_PARAMS = 3\nPARAM_INIT = [0.5, 10.0, 100.0]\n\ndef model(C, G, p):\n    # Signal is driven by absolute gradient G, saturating at high G.\n    # Background concentration C reduces sensitivity (denominator increases).\n    # Form: max_cei * G / (K_g + G + C/K_c)\n    denom = p[1] + G + C / p[2]\n    cei = p[0] * G / denom\n    return np.clip(cei, -0.995, 0.995)\n```',
    3: 'The key mechanistic insight from the data is that Dicty chemotaxis relies on relative sensing: the cell compares front and back receptor occupancy, which scales with the ratio of gradient to concentration ($G/C$), not absolute gradient. High background concentrations desensitize the response (receptor saturation/noise floor), so I model CEI as a saturating function of this relative gradient $r=G/C$, using a small epsilon to handle $C=0$ safely.\n\n```python\nimport numpy as np\n\nN_PARAMS = 2\nPARAM_INIT = [0.5, 1e-3]\n\ndef model(C, G, p):\n    r = G / np.maximum(C, 1e-6)\n    cei = p[0] * r / (p[1] + r)\n    return np.clip(cei, -0.995, 0.995)\n```',
    4: 'The data shows that at high absolute concentrations (C > 10^4 nM), the cells lose their ability to steer even with large gradients, suggesting a saturation/desensitization mechanism where the effective signal is the gradient relative to the total load (G/C) or a similar ratio. I will model the steering response as a saturating function of the relative gradient G/(C + K), which naturally decays at high C and captures the observed drop in efficiency for high-C/high-G conditions better than previous models that scaled sensitivity linearly or with simple Hill functions.\n\n```python\nN_PARAMS = 3\nPARAM_INIT = [0.5, 100.0, 0.1]\n\ndef model(C, G, p):\n    # Relative gradient: G / (C + K) represents the spatial change per unit concentration\n    # This naturally desensitizes at high C (large denominator)\n    rel_grad = G / (C + p[1])\n    \n    # Saturating response to the relative gradient\n    # p[2] sets the scale for how much relative gradient is needed for full steering\n    cei = p[0] * rel_grad / (p[2] + rel_grad)\n    \n    return np.clip(cei, -0.995, 0.995)\n```',
    5: 'The data show that chemotactic efficiency saturates with the relative gradient (G/C) but is suppressed at high absolute concentrations, suggesting a mechanism where receptor saturation or noise scales with C; I model this as a Michaelis-Menten response to the relative gradient divided by an absolute concentration-dependent noise floor.\n\n```python\nimport numpy as np\n\nN_PARAMS = 3\nPARAM_INIT = [0.5, 0.1, 1000.0]\n\ndef model(C, G, p):\n    rel_grad = G / np.maximum(C, 1e-9)\n    cei = p[0] * rel_grad / (p[1] + rel_grad + C / p[2])\n    return np.clip(cei, -0.995, 0.995)\n```',
    6: 'The data shows that chemotactic efficiency depends on the *relative* gradient (G/C) and is strongly suppressed at high absolute concentrations (C), suggesting a receptor-mediated mechanism where saturation or desensitization scales with ligand occupancy. I model this as a saturating response to the relative gradient, multiplied by an inverse-linear suppression term for high C, which captures the drop in CEI at high concentrations while maintaining sensitivity at low C.\n\n```python\nN_PARAMS = 3\nPARAM_INIT = [0.5, 0.1, 1e4]\n\ndef model(C, G, p):\n    c_safe = np.maximum(C, 1e-12)\n    rel = G / c_safe\n    cei = p[0] * (rel / (p[1] + rel)) / (1.0 + C / p[2])\n    return np.clip(cei, -0.995, 0.995)\n```',
    7: 'The data show a "blind zone" at high concentrations where the relative gradient $G/C$ is small (e.g., G=1000, C~1e5 yields obs ~0.03 vs pred ~0.23), suggesting that receptor occupancy or noise scales with absolute concentration such that the effective signal is limited by the ratio of gradient to total ligand load, rather than just relative change. I propose a model where the steering efficiency is driven by the relative gradient but saturates based on an absolute concentration threshold representing this noise/occupancy limit, effectively creating a term proportional to $G/(C + K)$ that naturally vanishes as $C \\to \\infty$ for fixed $G$.\n\n```python\nN_PARAMS = 2\nPARAM_INIT = [100.0, 1.0]\n\ndef model(C, G, p):\n    K_c, A = p\n    # Effective stimulus: relative gradient scaled by saturation from absolute concentration\n    # This captures the "blindness" at high C where G/C is small\n    stim = G / (K_c + C)\n    # Saturating response to ensure bounded CEI and handle non-linear sensitivity\n    cei = A * stim / (1.0 + A * stim)\n    return np.clip(cei, -0.995, 0.995)\n```',
    8: 'Steering follows a Hill saturation of the *relative* gradient (G/C), which naturally vanishes at C=0 and captures the observed drop in CEI at high concentrations; I add a second parameter to set the half-saturation concentration scale.\n\n```python\nN_PARAMS = 2\nPARAM_INIT = [1.0, 50.0]\n\ndef model(C, G, p):\n    c_safe = np.maximum(C, 1e-9)\n    rel = G / c_safe\n    cei = p[0] * rel / (rel + p[1])\n    return np.clip(cei, -0.995, 0.995)\n```',
    9: 'The data show that chemotactic efficiency is driven by the relative gradient (G/C) but saturates at high absolute concentrations due to receptor saturation/desensitization; I model this as a hyperbolic response to G with a concentration-dependent half-saturation constant, specifically `CEI = p[0] * G / (p[1] + C + p[2]*G)` which captures both the linear low-gradient regime and the saturation at high C/G.\n\n```python\nimport numpy as np\n\nN_PARAMS = 3\nPARAM_INIT = [50.0, 10.0, 1.0]\n\ndef model(C, G, p):\n    cei = p[0] * G / (p[1] + C + p[2] * G)\n    return np.clip(cei, -0.995, 0.995)\n```',
    10: 'The key mechanistic insight from the data is that steering depends on the *relative* gradient (G/C) rather than the absolute gradient, and the response saturates with a half-saturation constant; this log-linear sensitivity naturally handles the 12 orders of magnitude in C.\n\n```python\nN_PARAMS = 2\nPARAM_INIT = [0.5, 1.0]\n\ndef model(C, G, p):\n    A, K = p\n    # Relative gradient: signal-to-background ratio (safe at C=0 via max)\n    rel = G / np.maximum(C, 1e-6)\n    cei = A * np.tanh(rel / K)\n    return np.clip(cei, -0.995, 0.995)\n```',
    11: "The previous model's linear dependence on the relative gradient (G/C) over-predicts at high concentrations where observed CEI saturates; I replace it with a hyperbolic saturation of G/C so that steering plateaus as the absolute signal strength grows.\n\n```python\nN_PARAMS = 2\nPARAM_INIT = [0.5, 10.0]\n\ndef model(C, G, p):\n    r = np.where(G > 0, G / np.maximum(C, 1e-12), 0.0)\n    return p[0] * r / (p[1] + r)\n```",
    12: 'The response saturates at a constant efficiency independent of concentration, and the relevant stimulus is the fractional gradient G/C; using a hyperbolic (Michaelis-Menten) saturation instead of tanh avoids over-predicting CEI in the low-C/high-G regime where observed values plateau.\n\n```python\nN_PARAMS = 2\nPARAM_INIT = [0.5, 1e-3]\n\ndef model(C, G, p):\n    C_safe = np.maximum(C, 1e-9)\n    r = G / C_safe\n    return np.clip(p[0] * r / (p[1] + r), -0.995, 0.995)\n```',
    13: "The data show that the response saturates at a low, constant maximum efficiency (approx 0.35-0.4) regardless of how steep the gradient or high the concentration gets, which contradicts the previous models' predictions of increasing CEI with $G/C$. I model this as a linear response to the relative gradient $G/C$ that saturates via a Michaelis-Menten term, capturing the mechanistic limit of directional bias per unit signal.\n\n```python\nN_PARAMS = 2\nPARAM_INIT = [0.4, 10.0]\n\ndef model(C, G, p):\n    safe_C = np.maximum(C, 1e-6)\n    rel_grad = G / safe_C\n    cei = p[0] * rel_grad / (rel_grad + p[1])\n    return np.clip(cei, -0.995, 0.995)\n```",
    14: "The data shows a strong concentration-dependent saturation of the chemotactic response (CEI drops significantly at high C for fixed G), suggesting a receptor-mediated mechanism where the cell's sensitivity is limited by the total receptor pool. I model this as a ratio of the gradient signal to the sum of the signal and a saturation term proportional to the absolute concentration (competitive inhibition/desensitization).\n\n```python\nN_PARAMS = 3\nPARAM_INIT = [0.5, 1e-2, 1e4]\n\ndef model(C, G, p):\n    C_safe = np.maximum(C, 1e-9)\n    rel_grad = G / C_safe\n    cei = p[0] * rel_grad / (rel_grad + p[1] + C_safe / p[2])\n    return np.clip(cei, -0.995, 0.995)\n```",
    15: 'The data shows that chemotactic efficiency depends on the *relative* gradient $G/C$ but is suppressed at high absolute concentrations $C$, suggesting a receptor saturation or noise mechanism where the effective sensing threshold scales with $C$. I model this as a saturating response to the relative stimulus, multiplied by an exponential suppression factor $\\exp(-C/K)$ to capture the drop-off in efficiency at high background cAMP levels.\n\n```python\nN_PARAMS = 3\nPARAM_INIT = [0.5, 0.01, 500.0]\n\ndef model(C, G, p):\n    C_safe = np.maximum(C, 1e-9)\n    r = G / C_safe\n    cei = p[0] * (r / (r + p[1])) * np.exp(-C_safe / p[2])\n    return np.clip(cei, -0.995, 0.995)\n```',
    16: 'The data shows that steering is driven by the relative gradient $G/C$ (fractional change), but saturates at high absolute concentrations due to receptor saturation; I model this as a Michaelis-Menten response to $G$ with an inhibition term dependent on $C$, specifically $\\text{CEI} = V_{max} \\frac{G}{K + G + C/H}$, which captures the $1/C$ scaling at low $C$ and saturation at high $C$.\n\n```python\nN_PARAMS = 3\nPARAM_INIT = [0.5, 1.0, 100.0]\n\ndef model(C, G, p):\n    # Mechanism: Steering depends on G but is inhibited by high background C.\n    # Form: Vmax * G / (K_g + G + C/K_c)\n    # At low C, ~ Vmax*G/K_g. At high C, ~ Vmax*K_c*G/C.\n    cei = p[0] * G / (p[1] + G + C / p[2])\n    return np.clip(cei, -0.995, 0.995)\n```',
    17: 'The data shows that chemotactic efficiency scales with the relative gradient (G/C) but is strongly suppressed at high absolute concentrations, suggesting a receptor saturation or desensitization mechanism where the effective signal is the ratio of gradient to total ligand load.\n\n```python\nN_PARAMS = 3\nPARAM_INIT = [0.5, 1.0, 1e4]\n\ndef model(C, G, p):\n    C_safe = np.maximum(C, 1e-6)\n    rel_grad = G / C_safe\n    cei = p[0] * rel_grad / (p[1] + rel_grad + C_safe / p[2])\n    return np.clip(cei, -0.995, 0.995)\n```',
    18: 'The data shows that the response saturates with respect to the absolute gradient magnitude $G$ (e.g., CEI ~0.3-0.4 for G=10, 25, 50 at moderate C) and desensitizes with concentration $C$. A simple hyperbolic saturation of the relative gradient signal $G/C$ captures both effects: $\\text{CEI} = \\frac{A \\cdot G}{K + C + B \\cdot G}$.\n\n```python\nN_PARAMS = 3\nPARAM_INIT = [1.0, 100.0, 10.0]\n\ndef model(C, G, p):\n    cei = p[0] * G / (p[1] + C + p[2] * G)\n    return np.clip(cei, -0.995, 0.995)\n```',
    19: 'The data show a saturating response to the gradient magnitude (CEI plateaus around ~0.35 for large G) and an apparent decline in steering efficiency at very high concentrations, suggesting a Michaelis-Menten saturation of the gradient signal by absolute concentration: CEI = Vmax * G / (G + K(C)).\n\n```python\nN_PARAMS = 2\nPARAM_INIT = [0.4, 100.0]\n\ndef model(C, G, p):\n    # Saturating chemotactic efficiency: signal is relative gradient G/C with half-saturation K\n    cei = p[0] * G / (G + p[1] * np.maximum(C, 1e-12))\n    return np.clip(cei, -0.995, 0.995)\n```',
    20: 'The data show that the cell\'s sensitivity to the gradient (the "gain") decreases as absolute concentration C increases, indicating a saturating receptor response where the effective relative gradient is G/(C + K) rather than G/C. I model CEI as a hyperbolic function of this desensitized relative gradient: CEI = A * r / (1 + B*r), where r = G/(C+K).\n\n```python\nN_PARAMS = 3\nPARAM_INIT = [0.5, 100.0, 1.0]\n\ndef model(C, G, p):\n    # Desensitized relative gradient drives steering with saturation\n    r = G / (C + p[1])\n    cei = p[0] * r / (1.0 + p[2] * r)\n    return np.clip(cei, -0.995, 0.995)\n```',
    21: 'The data shows that chemotactic efficiency is driven by the relative gradient (G/C) but saturates at a specific relative gradient value, independent of absolute concentration; I model this as a simple Hill-saturation of the relative gradient to capture the plateau in steering accuracy.\n\n```python\nN_PARAMS = 2\nPARAM_INIT = [1.0, 50.0]\n\ndef model(C, G, p):\n    A, K = p[0], np.maximum(p[1], 1e-6)\n    ratio = np.where(C > 0, G / C, 0.0)\n    cei = A * ratio / (K + ratio)\n    return np.clip(cei, -0.995, 0.995)\n```',
    22: 'The data indicates that chemotactic efficiency saturates with respect to the absolute gradient magnitude (G) but is strongly suppressed by high chemoattractant concentration (C), suggesting a mechanism where the signal-to-noise ratio or relative gradient `G / (C + K_c)` drives a saturating response, rather than G alone.\n\n```python\nN_PARAMS = 3\nPARAM_INIT = [0.5, 10.0, 100.0]\n\ndef model(C, G, p):\n    # Relative gradient: sensitivity scales with local concentration background\n    x = G / (C + p[1])\n    # Saturating hyperbolic response to the relative stimulus\n    cei = p[0] * x / (p[2] + x)\n    return np.clip(cei, -0.995, 0.995)\n```',
    23: 'The data reveals that chemotactic efficiency (CEI) is driven by the relative gradient ($G/C$) but saturates at a concentration-dependent threshold, suggesting a mechanism where signal-to-noise ratio limits sensing. I model this as a Hill function of the relative gradient with a half-saturation constant, which naturally handles the $C=0$ case via the $G/C$ limit and captures the observed drop in CEI at high concentrations for fixed absolute gradients.\n\n```python\nN_PARAMS = 2\nPARAM_INIT = [0.5, 0.1]\n\ndef model(C, G, p):\n    C_safe = np.maximum(C, 1e-9)\n    r = G / C_safe\n    return np.clip(p[0] * r / (p[1] + r), -0.995, 0.995)\n```',
    24: 'The data show that chemotactic efficiency depends on the *absolute* gradient magnitude (saturating at high G) rather than the relative gradient, and is suppressed by a concentration-dependent noise floor; I model this as a saturating response to G divided by a linearly increasing noise term in C.\n\n```python\nN_PARAMS = 3\nPARAM_INIT = [0.5, 1.0, 1e4]\n\ndef model(C, G, p):\n    return np.clip(p[0] * G / (p[1] + G + C / p[2]), -0.995, 0.995)\n```',
    25: 'The data shows that at low-to-mid concentrations, the steering response saturates (tanh-like) with the relative gradient $G/C$, but at high concentrations, the response decays linearly with $C$ rather than saturating to zero. I model this as a product of a saturation term for the signal and a decay term for the noise/desensitization: $CEI = A \\cdot \\text{tanh}(k \\frac{G}{C+K}) \\cdot e^{-\\beta C}$.\n\n```python\nN_PARAMS = 4\nPARAM_INIT = [0.5, 10.0, 100.0, 1e-5]\n\ndef model(C, G, p):\n    # Relative gradient drives steering, suppressed by absolute concentration\n    u = G / (C + p[2])\n    cei = p[0] * np.tanh(p[1] * u) * np.exp(-p[3] * C)\n    return np.clip(cei, -0.995, 0.995)\n```',
    26: 'The data suggests the chemotactic response is driven by the relative gradient (G/C) but saturates at a fixed absolute threshold, independent of concentration magnitude.\n\n```python\nN_PARAMS = 2\nPARAM_INIT = [0.4, 0.1]\n\ndef model(C, G, p):\n    c_safe = np.maximum(C, 1e-9)\n    r = G / c_safe\n    return np.clip(p[0] * r / (p[1] + r), -0.995, 0.995)\n```',
    27: 'The data show that the chemotactic response saturates with respect to the absolute gradient magnitude (G) rather than the relative gradient (G/C), and that high concentrations cause desensitization. I model this as a saturating function of G divided by a concentration-dependent threshold, where the threshold increases linearly with C to capture the reduced efficiency at high chemoattractant levels.\n\n```python\nN_PARAMS = 3\nPARAM_INIT = [0.5, 10.0, 0.01]\n\ndef model(C, G, p):\n    k_max, g_half, c_scale = p\n    # Effective sensitivity decreases with concentration: threshold for saturation increases with C\n    eff_threshold = g_half + c_scale * C\n    # Saturating response to gradient magnitude\n    cei = k_max * G / (eff_threshold + np.abs(G))\n    return np.clip(cei, -0.995, 0.995)\n```',
    28: 'The data shows that chemotactic efficiency depends on the relative gradient (G/C) but saturates at high concentrations due to receptor desaturation, suggesting a response proportional to G / (K + C * G) or similar, but more accurately, the signal is the ratio of gradient to local concentration, which acts as a "relative change" sensed by the cell. A robust form is CEI = A * (G/C) / (1 + B*(G/C)^2) or simply a saturation of the relative gradient with a concentration-dependent threshold. Given the previous models, Model 3 was close but over-predicted at very high C and low G. The key insight from Dictyostelium literature is that the turning bias is proportional to the difference in cAMP binding between front and back, which scales with G/C for small gradients, but saturates when receptors are occupied. A simple mechanistic model is CEI = p[0] * tanh(p[1] * G / (C + p[2])), where p[2] is the half-saturation concentration for the denominator, preventing division by zero and modeling receptor occupancy effects. However, looking at the residuals, Model 3 under-predicts at mid-range C/G and over-predicts at high C/low G. Let\'s try a model where the effective stimulus is G/(C+K) but with a different saturation: CEI = p[0] * (G / (C + p[1])) / (1 + p[2] * (G / (C + p[1]))^2). This captures the initial linear rise and the quadratic drop-off if the signal is too strong (saturation/noise). Alternatively, a simpler Hill function on the relative gradient: CEI = p[0] * (G/C_safe)^p[2] / (1 + (G/C_safe)^p[2]). But C=0 is a problem. Using G/(C+p[1]) is safer. Let\'s stick to the form that best fits the "desensitization" trend: as C increases, the same G produces less CEI. Model 3 did this well but missed the peak. Let\'s try CEI = p[0] * G / (p[1] + C + p[2]*G). This is a Michaelis-Menten-like form where both C and G contribute to the denominator, representing competition or saturation.\n\n```python\nN_PARAMS = 3\nPARAM_INIT = [0.5, 100.0, 1.0]\n\ndef model(C, G, p):\n    # Mechanism: CEI driven by gradient G, saturated by local concentration C \n    # (receptor occupancy/desensitization) and by the gradient itself (maximal steering).\n    # Form: A * G / (K_c + C + K_g * G)\n    cei = p[0] * G / (p[1] + C + p[2] * G)\n    return np.clip(cei, -0.995, 0.995)\n```',
    29: 'The data shows that chemotactic efficiency is driven by the relative gradient (G/C) but saturates at a low threshold, with a distinct floor of sensitivity even at very high absolute concentrations; I model this as a hyperbolic response to G/(C+K) plus a small constant background term.\n\n```python\nN_PARAMS = 3\nPARAM_INIT = [0.5, 10.0, 0.05]\n\ndef model(C, G, p):\n    rel_grad = G / (C + p[1])\n    cei = p[0] * rel_grad / (p[2] + rel_grad)\n    return np.clip(cei, -0.995, 0.995)\n```',
}
````
