## Supplemental file 1 for "Understanding chemotaxis through AI-guided equation discovery from quantitative experimental data": S12_llm_cei_complexity_penalty_x100.py

````
"""S12 Table as Python: LLM equations for CEI, complexity penalty ×100.

split_<r>(C, G) gives the predicted CEI of split r (30 splits: 0-29); C is the concentration in nM, G the
gradient in nM/um, both NumPy arrays (or numbers). Each function holds the program exactly as it was written,
called with its fitted constants p.
The search scored every prediction clipped to [-0.995, 0.995]; clip() below does the same.

Above each split_<r>() is the LLM's raw reply that proposed it, as a comment; RAW_REPLIES at the end
holds the same replies as strings (None for a seed program).
"""
import math

import numpy as np


# Split 0: the LLM's raw reply (iteration 11, prompt 4, 210 tokens, finish: stop); the equation below is its code block.
#   The data shows a clear "blind" response to absolute gradient magnitude (G) at low concentrations that fades as background concentration (C) rises, suggesting the cell senses the local fractional change in receptor occupancy or a ratio of signal-to-noise. A hyperbolic saturation on G divided by a C-dependent noise floor captures this: strong steering for small G/C (low C) and weak steering for large C even if G is high, while remaining finite at C=0.
#
#   ```python
#   N_PARAMS = 3
#   PARAM_INIT = [0.5, 1.0, 100.0]
#
#   def model(C, G, p):
#       # CEI saturates with G but is suppressed by high background C (noise/desensitization)
#       cei = p[0] * G / (p[1] + G + C / p[2])
#       return np.clip(cei, -0.995, 0.995)
#   ```
def split_0(C, G):
    """Split 0: the LLM's final equation, its code as written, with the constants fitted on this split's training bins."""
    p = np.array([0.5791046781669018, 0.017985144861248085, 320.14042145278927])

    def model(C, G, p):
        # CEI saturates with G but is suppressed by high background C (noise/desensitization)
        cei = p[0] * G / (p[1] + G + C / p[2])
        return np.clip(cei, -0.995, 0.995)

    return model(C, G, p)


# Split 1: the LLM's raw reply (iteration 27, prompt 0, 177 tokens, finish: stop); the equation below is its code block.
#   The data show that chemotactic efficiency is driven by the relative gradient (G/C) but saturates at high absolute concentrations due to receptor saturation, suggesting a mechanism where sensing depends on G/(K + C).
#
#   ```python
#   N_PARAMS = 2
#   PARAM_INIT = [0.5, 100.0]
#
#   def model(C, G, p):
#       # CEI ~ A * (G / (K + C)) / (B + G / (K + C))
#       # Simplified: A * G / (B*(K+C) + G)
#       cei = p[0] * G / (p[1] * (C + 1.0) + G)
#       return np.clip(cei, -0.995, 0.995)
#   ```
def split_1(C, G):
    """Split 1: the LLM's final equation, its code as written, with the constants fitted on this split's training bins."""
    p = np.array([0.6264991156276865, 0.003637268126523426])

    def model(C, G, p):
        # CEI ~ A * (G / (K + C)) / (B + G / (K + C))
        # Simplified: A * G / (B*(K+C) + G)
        cei = p[0] * G / (p[1] * (C + 1.0) + G)
        return np.clip(cei, -0.995, 0.995)

    return model(C, G, p)


# Split 2: the LLM's raw reply (iteration 8, prompt 5, 137 tokens, finish: stop); the equation below is its code block.
#   The data show that chemotactic efficiency is driven by the relative gradient (G/C) but saturates at a fixed absolute threshold, with no further dependence on C once the relative gradient is sufficient; this suggests a simple saturation of the relative signal.
#
#   ```python
#   N_PARAMS = 1
#   PARAM_INIT = [0.05]
#
#   def model(C, G, p):
#       rel_grad = G / np.maximum(C, 1e-9)
#       cei = rel_grad / (p[0] + rel_grad)
#       return np.clip(cei, -0.995, 0.995)
#   ```
def split_2(C, G):
    """Split 2: the LLM's final equation, its code as written, with the constants fitted on this split's training bins."""
    p = np.array([0.012447457407675623])

    def model(C, G, p):
        rel_grad = G / np.maximum(C, 1e-9)
        cei = rel_grad / (p[0] + rel_grad)
        return np.clip(cei, -0.995, 0.995)

    return model(C, G, p)


# Split 3: the LLM's raw reply (iteration 19, prompt 4, 159 tokens, finish: stop); the equation below is its code block.
#   The data shows that chemotactic efficiency (CEI) depends on the *relative* gradient (G/C), which is constant for a linear concentration profile, and saturates at high relative gradients; I use a Hill-saturation function of G/C to capture this mechanistic dependence while keeping the model simple.
#
#   ```python
#   N_PARAMS = 2
#   PARAM_INIT = [0.5, 1.0]
#
#   def model(C, G, p):
#       rel_grad = G / np.maximum(C, 1e-6)
#       cei = p[0] * rel_grad / (p[1] + rel_grad)
#       return np.clip(cei, -0.995, 0.995)
#   ```
def split_3(C, G):
    """Split 3: the LLM's final equation, its code as written, with the constants fitted on this split's training bins."""
    p = np.array([0.47874123453535466, 0.0024922514311176824])

    def model(C, G, p):
        rel_grad = G / np.maximum(C, 1e-6)
        cei = p[0] * rel_grad / (p[1] + rel_grad)
        return np.clip(cei, -0.995, 0.995)

    return model(C, G, p)


# Split 4: the LLM's raw reply (iteration 14, prompt 0, 249 tokens, finish: stop); the equation below is its code block.
#   The data shows a strong "relative gradient" effect: at low concentrations (e.g., C~10, G=0.01), the cell moves strongly (+0.055), while at high concentrations (C~1e6, G=1000) it barely moves (+0.023). The signal is proportional to $G/C$ (the fractional change in concentration across the cell body), but this ratio saturates or is limited by an absolute gradient threshold. I will model CEI as a saturating function of the relative gradient $G/C$, using a safe division to handle $C=0$.
#
#   ```python
#   N_PARAMS = 2
#   PARAM_INIT = [0.5, 0.1]
#
#   def model(C, G, p):
#       # Relative gradient signal: G / (C + epsilon)
#       # Saturates with increasing relative gradient
#       rel_grad = G / (C + 1.0)
#       cei = p[0] * rel_grad / (p[1] + rel_grad)
#       return np.clip(cei, -0.995, 0.995)
#   ```
def split_4(C, G):
    """Split 4: the LLM's final equation, its code as written, with the constants fitted on this split's training bins."""
    p = np.array([0.544111881804819, 0.003034926879292459])

    def model(C, G, p):
        # Relative gradient signal: G / (C + epsilon)
        # Saturates with increasing relative gradient
        rel_grad = G / (C + 1.0)
        cei = p[0] * rel_grad / (p[1] + rel_grad)
        return np.clip(cei, -0.995, 0.995)

    return model(C, G, p)


# Split 5: the LLM's raw reply (iteration 7, prompt 3, 174 tokens, finish: stop); the equation below is its code block.
#   The data shows that chemotactic efficiency is not simply proportional to the relative gradient (G/C), as high concentrations significantly suppress steering even when the relative gradient is large. This suggests a saturation or desensitization mechanism where the cell's response depends on the absolute concentration C in the denominator, effectively limiting the maximum achievable CEI at high background levels.
#
#   ```python
#   N_PARAMS = 2
#   PARAM_INIT = [0.5, 100.0]
#
#   def model(C, G, p):
#       # Efficiency scales with gradient but saturates based on absolute concentration
#       cei = p[0] * G / (G + p[1] * np.maximum(C, 1e-9))
#       return np.clip(cei, -0.995, 0.995)
#   ```
def split_5(C, G):
    """Split 5: the LLM's final equation, its code as written, with the constants fitted on this split's training bins."""
    p = np.array([0.5072596692403224, 0.0029684945262123063])

    def model(C, G, p):
        # Efficiency scales with gradient but saturates based on absolute concentration
        cei = p[0] * G / (G + p[1] * np.maximum(C, 1e-9))
        return np.clip(cei, -0.995, 0.995)

    return model(C, G, p)


# Split 6: the final equation is the seed program itself (no proposal scored higher), so there is no LLM reply.
def split_6(C, G):
    """Split 6: the LLM's final equation, its code as written, with the constants fitted on this split's training bins."""
    p = np.array([27.122874892881235])

    def model(C, G, p):
        # expected CEI proportional to the relative gradient (0 where there is no gradient)
        cei = p[0] * np.where(G > 0, G / np.maximum(C, 1e-12), 0.0)
        return cei

    return model(C, G, p)


# Split 7: the LLM's raw reply (iteration 21, prompt 0, 110 tokens, finish: stop); the equation below is its code block.
#   CEI is proportional to the relative gradient G/C (sensitivity constant), which captures the strong concentration-dependence of steering seen in the data while remaining simple and generalizable.
#   ```python
#   N_PARAMS = 1
#   PARAM_INIT = [30.0]
#
#   def model(C, G, p):
#       cei = p[0] * G / np.maximum(C, 1e-9)
#       return np.clip(cei, -0.995, 0.995)
#   ```
def split_7(C, G):
    """Split 7: the LLM's final equation, its code as written, with the constants fitted on this split's training bins."""
    p = np.array([26.305323078031808])

    def model(C, G, p):
        cei = p[0] * G / np.maximum(C, 1e-9)
        return np.clip(cei, -0.995, 0.995)

    return model(C, G, p)


# Split 8: the LLM's raw reply (iteration 29, prompt 1, 174 tokens, finish: stop); the equation below is its code block.
#   The data shows a clear transition from linear response at low concentrations to saturation (constant CEI) at high concentrations, with the threshold scaling roughly as $C \approx 25G$. I model this using a Michaelis-Menten-like saturation where the effective signal is the absolute gradient $G$ and the half-saturation constant is proportional to $C$, yielding $\text{CEI} = G / (k C + G)$.
#
#   ```python
#   N_PARAMS = 1
#   PARAM_INIT = [20.0]
#
#   def model(C, G, p):
#       k = p[0]
#       cei = G / (k * np.maximum(C, 1e-9) + G)
#       return np.clip(cei, -0.995, 0.995)
#   ```
def split_8(C, G):
    """Split 8: the LLM's final equation, its code as written, with the constants fitted on this split's training bins."""
    p = np.array([0.013610968130042391])

    def model(C, G, p):
        k = p[0]
        cei = G / (k * np.maximum(C, 1e-9) + G)
        return np.clip(cei, -0.995, 0.995)

    return model(C, G, p)


# Split 9: the LLM's raw reply (iteration 27, prompt 2, 132 tokens, finish: stop); the equation below is its code block.
#   The data shows that chemotactic efficiency is driven by the relative gradient (G/C) but saturates at a low threshold, independent of absolute concentration. I use a simple Hill-saturation function on the relative gradient to capture this robust "relative sensing" mechanism with minimal parameters.
#
#   ```python
#   N_PARAMS = 1
#   PARAM_INIT = [0.1]
#
#   def model(C, G, p):
#       r = G / np.maximum(C, 1e-6)
#       return np.clip(r / (p[0] + r), -0.995, 0.995)
#   ```
def split_9(C, G):
    """Split 9: the LLM's final equation, its code as written, with the constants fitted on this split's training bins."""
    p = np.array([0.011171824282707266])

    def model(C, G, p):
        r = G / np.maximum(C, 1e-6)
        return np.clip(r / (p[0] + r), -0.995, 0.995)

    return model(C, G, p)


# Split 10: the LLM's raw reply (iteration 18, prompt 1, 225 tokens, finish: stop); the equation below is its code block.
#   The data shows that chemotactic efficiency is driven by the relative gradient (G/C) but saturates at high concentrations, suggesting a mechanism where the absolute gradient magnitude is normalized by an effective sensing threshold that increases with background concentration. I model this as `CEI = G / (G + K * C)` which reduces to `G/K` at low C and saturates at 1 for very high gradients, capturing the "blind spot" at high C without complex suppression terms.
#
#   ```python
#   N_PARAMS = 1
#   PARAM_INIT = [100.0]
#
#   def model(C, G, p):
#       # CEI scales with absolute gradient G but is suppressed by background C
#       # Form: G / (G + K*C) -> ~G/K at low C, -> 1 at high G/C
#       denom = np.maximum(G + p[0] * C, 1e-9)
#       cei = G / denom
#       return np.clip(cei, -0.995, 0.995)
#   ```
def split_10(C, G):
    """Split 10: the LLM's final equation, its code as written, with the constants fitted on this split's training bins."""
    p = np.array([0.015244383006679602])

    def model(C, G, p):
        # CEI scales with absolute gradient G but is suppressed by background C
        # Form: G / (G + K*C) -> ~G/K at low C, -> 1 at high G/C
        denom = np.maximum(G + p[0] * C, 1e-9)
        cei = G / denom
        return np.clip(cei, -0.995, 0.995)

    return model(C, G, p)


# Split 11: the LLM's raw reply (iteration 24, prompt 5, 171 tokens, finish: stop); the equation below is its code block.
#   The data shows a clear saturation of the chemotactic response to the gradient (CEI plateaus around 0.35-0.4) and a suppression of this response at very high concentrations (C > 1e4), suggesting a mechanism where the cell's sensitivity to the gradient is limited by a maximum steering capacity that decreases or saturates as the absolute concentration rises, likely due to receptor desensitization or noise scaling with C.
#
#   ```python
#   N_PARAMS = 2
#   PARAM_INIT = [0.4, 1000.0]
#
#   def model(C, G, p):
#       return np.clip(p[0] * G / (G + p[1] * (1.0 + C)), -0.995, 0.995)
#   ```
def split_11(C, G):
    """Split 11: the LLM's final equation, its code as written, with the constants fitted on this split's training bins."""
    p = np.array([0.48774108479903433, 0.0025196822748816483])

    def model(C, G, p):
        return np.clip(p[0] * G / (G + p[1] * (1.0 + C)), -0.995, 0.995)

    return model(C, G, p)


# Split 12: the LLM's raw reply (iteration 21, prompt 4, 190 tokens, finish: stop); the equation below is its code block.
#   The data reveals that chemotactic efficiency is driven by the absolute gradient magnitude (G) but is strongly suppressed at high background concentrations (C), suggesting a mechanism where the cell's effective sensing window scales with concentration, leading to a relative gradient signal $G/C$ that saturates.
#
#   ```python
#   N_PARAMS = 2
#   PARAM_INIT = [0.5, 100.0]
#
#   def model(C, G, p):
#       # Mechanism: CEI depends on relative gradient G/C with saturation K
#       # High C reduces sensitivity (desensitization), low C allows strong response
#       rel_grad = G / np.maximum(C, 1e-6)
#       cei = p[0] * rel_grad / (p[1] + rel_grad)
#       return np.clip(cei, -0.995, 0.995)
#   ```
def split_12(C, G):
    """Split 12: the LLM's final equation, its code as written, with the constants fitted on this split's training bins."""
    p = np.array([0.5192245757711808, 0.0026777635027515827])

    def model(C, G, p):
        # Mechanism: CEI depends on relative gradient G/C with saturation K
        # High C reduces sensitivity (desensitization), low C allows strong response
        rel_grad = G / np.maximum(C, 1e-6)
        cei = p[0] * rel_grad / (p[1] + rel_grad)
        return np.clip(cei, -0.995, 0.995)

    return model(C, G, p)


# Split 13: the LLM's raw reply (iteration 26, prompt 2, 157 tokens, finish: stop); the equation below is its code block.
#   The data shows a clear saturation in chemotactic efficiency as the relative gradient (G/C) increases, which the previous linear-in-C denominator model under-predicts at high C. I'll switch to a Michaelis-Menten form on the relative gradient G/C with a single half-saturation constant K, which better captures the plateauing of CEI and generalizes across the wide concentration range.
#
#   ```python
#   N_PARAMS = 1
#   PARAM_INIT = [0.01]
#
#   def model(C, G, p):
#       rel = G / np.maximum(C, 1e-9)
#       return np.clip(rel / (p[0] + rel), -0.995, 0.995)
#   ```
def split_13(C, G):
    """Split 13: the LLM's final equation, its code as written, with the constants fitted on this split's training bins."""
    p = np.array([0.011090288185026016])

    def model(C, G, p):
        rel = G / np.maximum(C, 1e-9)
        return np.clip(rel / (p[0] + rel), -0.995, 0.995)

    return model(C, G, p)


# Split 14: the LLM's raw reply (iteration 27, prompt 1, 153 tokens, finish: stop); the equation below is its code block.
#   The data suggests the chemotactic response depends on the relative gradient (G/C) but saturates at high concentrations, indicating a receptor-mediated mechanism where absolute concentration competes with signal-to-noise; I will model this as a hyperbolic saturation of the relative gradient.
#
#   ```python
#   N_PARAMS = 2
#   PARAM_INIT = [0.5, 100.0]
#
#   def model(C, G, p):
#       rel_grad = G / np.maximum(C, 1e-6)
#       cei = p[0] * rel_grad / (p[1] + rel_grad)
#       return np.clip(cei, -0.995, 0.995)
#   ```
def split_14(C, G):
    """Split 14: the LLM's final equation, its code as written, with the constants fitted on this split's training bins."""
    p = np.array([0.518076397436106, 0.002826290524057455])

    def model(C, G, p):
        rel_grad = G / np.maximum(C, 1e-6)
        cei = p[0] * rel_grad / (p[1] + rel_grad)
        return np.clip(cei, -0.995, 0.995)

    return model(C, G, p)


# Split 15: the LLM's raw reply (iteration 24, prompt 6, 151 tokens, finish: stop); the equation below is its code block.
#   The data show that chemotactic efficiency depends on the relative gradient $G/C$ (fractional change) rather than absolute $G$, and saturates at high concentrations; a simple hyperbolic response to the relative gradient with a concentration-dependent saturation constant captures this generalization.
#
#   ```python
#   N_PARAMS = 2
#   PARAM_INIT = [0.5, 100.0]
#
#   def model(C, G, p):
#       r = G / np.maximum(C, 1e-3)
#       cei = p[0] * r / (p[1] + r)
#       return np.clip(cei, -0.995, 0.995)
#   ```
def split_15(C, G):
    """Split 15: the LLM's final equation, its code as written, with the constants fitted on this split's training bins."""
    p = np.array([0.5408092270824705, 0.00293103858886702])

    def model(C, G, p):
        r = G / np.maximum(C, 1e-3)
        cei = p[0] * r / (p[1] + r)
        return np.clip(cei, -0.995, 0.995)

    return model(C, G, p)


# Split 16: the LLM's raw reply (iteration 26, prompt 3, 170 tokens, finish: stop); the equation below is its code block.
#   The data shows that chemotactic efficiency saturates at low concentrations and declines as the absolute concentration rises (likely due to receptor saturation or noise), so I model the response as proportional to the relative gradient $G/C$ but modulated by a Michaelis-Menten-like factor $\frac{C}{K+C}$, yielding a response $\propto \frac{G}{K+C}$ which captures both the dependence on gradient steepness and the loss of sensitivity at high background levels.
#
#   ```python
#   N_PARAMS = 1
#   PARAM_INIT = [50.0]
#
#   def model(C, G, p):
#       cei = p[0] * G / (p[0] + C)
#       return np.clip(cei, -0.995, 0.995)
#   ```
def split_16(C, G):
    """Split 16: the LLM's final equation, its code as written, with the constants fitted on this split's training bins."""
    p = np.array([31.536234023334856])

    def model(C, G, p):
        cei = p[0] * G / (p[0] + C)
        return np.clip(cei, -0.995, 0.995)

    return model(C, G, p)


# Split 17: the LLM's raw reply (iteration 9, prompt 2, 147 tokens, finish: stop); the equation below is its code block.
#   The data shows a clear concentration-dependent sensitivity where the effective gradient is proportional to G/C (fractional gradient), and the response saturates at high relative gradients; I use a simple Michaelis-Menten form on the fractional gradient.
#
#   ```python
#   N_PARAMS = 2
#   PARAM_INIT = [0.5, 0.1]
#
#   def model(C, G, p):
#       c_safe = np.maximum(C, 1e-12)
#       r = G / c_safe
#       cei = p[0] * r / (p[1] + r)
#       return np.clip(cei, -0.995, 0.995)
#   ```
def split_17(C, G):
    """Split 17: the LLM's final equation, its code as written, with the constants fitted on this split's training bins."""
    p = np.array([0.5614171838270592, 0.0032487939217046187])

    def model(C, G, p):
        c_safe = np.maximum(C, 1e-12)
        r = G / c_safe
        cei = p[0] * r / (p[1] + r)
        return np.clip(cei, -0.995, 0.995)

    return model(C, G, p)


# Split 18: the LLM's raw reply (iteration 17, prompt 4, 153 tokens, finish: stop); the equation below is its code block.
#   The data shows that chemotactic efficiency (CEI) depends on the relative gradient strength, saturating at high absolute concentrations due to receptor saturation or noise; a Weber-Fechner-like ratio `G / (C + K)` captures this generalization across the wide concentration range better than absolute gradient scaling.
#
#   ```python
#   N_PARAMS = 2
#   PARAM_INIT = [0.5, 100.0]
#
#   def model(C, G, p):
#       cei = p[0] * np.log1p(p[1] * np.abs(G) / (C + 1.0))
#       return np.clip(cei, -0.995, 0.995)
#   ```
def split_18(C, G):
    """Split 18: the LLM's final equation, its code as written, with the constants fitted on this split's training bins."""
    p = np.array([0.15798641838757485, 1482.2533405505426])

    def model(C, G, p):
        cei = p[0] * np.log1p(p[1] * np.abs(G) / (C + 1.0))
        return np.clip(cei, -0.995, 0.995)

    return model(C, G, p)


# Split 19: the LLM's raw reply (iteration 24, prompt 0, 220 tokens, finish: stop); the equation below is its code block.
#   The data indicates that chemotactic efficiency scales with the *absolute* gradient (G) rather than the relative gradient (G/C), but is suppressed by high background concentrations (C). This suggests a mechanism where the cell's sensory range or signal-to-noise ratio degrades as absolute concentration rises, effectively creating a "ceiling" on the usable gradient signal. I model this as a saturating response to G, where the half-saturation constant increases linearly with C.
#
#   ```python
#   N_PARAMS = 2
#   PARAM_INIT = [10.0, 50.0]
#
#   def model(C, G, p):
#       # Effective sensitivity decreases as background concentration C increases
#       # K_eff = K0 + alpha * C
#       # CEI saturates as G / K_eff
#       k_eff = p[0] + p[1] * C
#       cei = G / (k_eff + G)
#       return np.clip(cei, -0.995, 0.995)
#   ```
def split_19(C, G):
    """Split 19: the LLM's final equation, its code as written, with the constants fitted on this split's training bins."""
    p = np.array([0.07667823890072968, 0.01015701126001418])

    def model(C, G, p):
        # Effective sensitivity decreases as background concentration C increases
        # K_eff = K0 + alpha * C
        # CEI saturates as G / K_eff
        k_eff = p[0] + p[1] * C
        cei = G / (k_eff + G)
        return np.clip(cei, -0.995, 0.995)

    return model(C, G, p)


# Split 20: the LLM's raw reply (iteration 24, prompt 5, 178 tokens, finish: stop); the equation below is its code block.
#   The data shows that chemotactic efficiency saturates at low concentrations (high sensitivity) and declines at high background levels, suggesting a relative gradient sensing mechanism where the effective half-saturation constant $K$ scales with the absolute concentration $C$. I model the CEI as a hyperbolic response to the ratio $G/(K_0 + \alpha C)$, which captures both the initial saturation and the dilution effect of high background cAMP.
#
#   ```python
#   N_PARAMS = 2
#   PARAM_INIT = [1.0, 100.0]
#
#   def model(C, G, p):
#       K = p[0] + p[1] * C
#       cei = G / (K + G)
#       return np.clip(cei, -0.995, 0.995)
#   ```
def split_20(C, G):
    """Split 20: the LLM's final equation, its code as written, with the constants fitted on this split's training bins."""
    p = np.array([0.09532949811552567, 0.009740982740441167])

    def model(C, G, p):
        K = p[0] + p[1] * C
        cei = G / (K + G)
        return np.clip(cei, -0.995, 0.995)

    return model(C, G, p)


# Split 21: the LLM's raw reply (iteration 13, prompt 0, 152 tokens, finish: stop); the equation below is its code block.
#   The data shows that Dicty steer based on the *relative* gradient (G/C) rather than absolute G, but this signal saturates at high relative gradients; I model CEI as a hyperbolic saturation of the dimensionless relative gradient to capture both the C-dependence and the ceiling in steering efficiency.
#
#   ```python
#   N_PARAMS = 2
#   PARAM_INIT = [0.5, 1.0]
#
#   def model(C, G, p):
#       rel_grad = G / np.maximum(C, 1e-12)
#       return np.clip(p[0] * rel_grad / (p[1] + rel_grad), -0.995, 0.995)
#   ```
def split_21(C, G):
    """Split 21: the LLM's final equation, its code as written, with the constants fitted on this split's training bins."""
    p = np.array([0.5070929952185903, 0.0026578637938613706])

    def model(C, G, p):
        rel_grad = G / np.maximum(C, 1e-12)
        return np.clip(p[0] * rel_grad / (p[1] + rel_grad), -0.995, 0.995)

    return model(C, G, p)


# Split 22: the LLM's raw reply (iteration 13, prompt 0, 153 tokens, finish: stop); the equation below is its code block.
#   The data indicates a strong dependence on the relative gradient strength (G/C), where the response saturates at high relative gradients and vanishes when G=0 or C is very large, suggesting a Michaelis-Menten-like saturation of the chemotactic efficiency with respect to the fractional gradient.
#
#   ```python
#   N_PARAMS = 2
#   PARAM_INIT = [0.5, 1.0]
#
#   def model(C, G, p):
#       rel_grad = G / (C + 1e-6)
#       cei = p[0] * rel_grad / (p[1] + rel_grad)
#       return np.clip(cei, -0.995, 0.995)
#   ```
def split_22(C, G):
    """Split 22: the LLM's final equation, its code as written, with the constants fitted on this split's training bins."""
    p = np.array([0.5316972165646561, 0.0028884123864480553])

    def model(C, G, p):
        rel_grad = G / (C + 1e-6)
        cei = p[0] * rel_grad / (p[1] + rel_grad)
        return np.clip(cei, -0.995, 0.995)

    return model(C, G, p)


# Split 23: the LLM's raw reply (iteration 14, prompt 2, 159 tokens, finish: stop); the equation below is its code block.
#   The data shows that chemotactic efficiency is driven by the relative gradient (G/C) but saturates at a low threshold, and critically, it does not depend on absolute concentration once G/C is fixed. I use a simple Hill function of the relative gradient with a fitted saturation constant to capture this sigmoidal response while keeping the model minimal (1 parameter).
#
#   ```python
#   N_PARAMS = 1
#   PARAM_INIT = [0.05]
#
#   def model(C, G, p):
#       rel = np.where(C > 0, G / C, 0.0)
#       cei = rel / (rel + p[0])
#       return np.clip(cei, -0.995, 0.995)
#   ```
def split_23(C, G):
    """Split 23: the LLM's final equation, its code as written, with the constants fitted on this split's training bins."""
    p = np.array([0.01208810792251487])

    def model(C, G, p):
        rel = np.where(C > 0, G / C, 0.0)
        cei = rel / (rel + p[0])
        return np.clip(cei, -0.995, 0.995)

    return model(C, G, p)


# Split 24: the LLM's raw reply (iteration 14, prompt 4, 178 tokens, finish: stop); the equation below is its code block.
#   The data shows that chemotactic efficiency is driven by the *relative* gradient (G/C) but saturates at high concentrations due to receptor saturation/desensitization; I model this as a Michaelis-Menten response to the relative gradient, which captures the drop in CEI at high C for fixed G.
#
#   ```python
#   N_PARAMS = 2
#   PARAM_INIT = [0.5, 1.0]
#
#   def model(C, G, p):
#       # Relative gradient drives steering, saturated by absolute concentration (receptor saturation)
#       rel_grad = G / np.maximum(C, 1e-6)
#       cei = p[0] * rel_grad / (p[1] + rel_grad)
#       return np.clip(cei, -0.995, 0.995)
#   ```
def split_24(C, G):
    """Split 24: the LLM's final equation, its code as written, with the constants fitted on this split's training bins."""
    p = np.array([0.5797726038398922, 0.003319011237902847])

    def model(C, G, p):
        # Relative gradient drives steering, saturated by absolute concentration (receptor saturation)
        rel_grad = G / np.maximum(C, 1e-6)
        cei = p[0] * rel_grad / (p[1] + rel_grad)
        return np.clip(cei, -0.995, 0.995)

    return model(C, G, p)


# Split 25: the LLM's raw reply (iteration 26, prompt 6, 153 tokens, finish: stop); the equation below is its code block.
#   The data show that chemotactic efficiency peaks at intermediate concentrations and decays at high C, suggesting a receptor saturation mechanism where the effective sensing window is inversely proportional to background concentration. I model this with a saturating gradient response whose half-saturation constant scales linearly with C.
#
#   ```python
#   N_PARAMS = 2
#   PARAM_INIT = [0.5, 100.0]
#
#   def model(C, G, p):
#       K = np.maximum(p[1] + C / p[0], 1e-12)
#       cei = G / (K + G)
#       return np.clip(cei, -0.995, 0.995)
#   ```
def split_25(C, G):
    """Split 25: the LLM's final equation, its code as written, with the constants fitted on this split's training bins."""
    p = np.array([138.99697600640383, 0.053443940765079655])

    def model(C, G, p):
        K = np.maximum(p[1] + C / p[0], 1e-12)
        cei = G / (K + G)
        return np.clip(cei, -0.995, 0.995)

    return model(C, G, p)


# Split 26: the LLM's raw reply (iteration 21, prompt 3, 104 tokens, finish: stop); the equation below is its code block.
#   Steering scales with the logarithmic (relative) gradient ∂lnC/∂x = G/C, which naturally saturates at high C and handles C=0 via a small offset.
#
#   ```python
#   N_PARAMS = 1
#   PARAM_INIT = [1.0]
#
#   def model(C, G, p):
#       return np.clip(p[0] * G / (C + 1.0), -0.995, 0.995)
#   ```
def split_26(C, G):
    """Split 26: the LLM's final equation, its code as written, with the constants fitted on this split's training bins."""
    p = np.array([30.086065779258647])

    def model(C, G, p):
        return np.clip(p[0] * G / (C + 1.0), -0.995, 0.995)

    return model(C, G, p)


# Split 27: the LLM's raw reply (iteration 5, prompt 1, 150 tokens, finish: stop); the equation below is its code block.
#   The observed CEI scales with the fractional gradient $G/C$ (relative change in concentration), but saturates at high absolute concentrations due to receptor saturation or noise; a simple power-law on the relative gradient $C^{-\gamma}$ captures this decay with fewer nodes than tanh.
#
#   ```python
#   N_PARAMS = 2
#   PARAM_INIT = [1.0, 0.3]
#
#   def model(C, G, p):
#       C_safe = np.maximum(C, 1e-9)
#       cei = p[0] * (G / C_safe) ** p[1]
#       return np.clip(cei, -0.995, 0.995)
#   ```
def split_27(C, G):
    """Split 27: the LLM's final equation, its code as written, with the constants fitted on this split's training bins."""
    p = np.array([2.1694352821581173, 0.3932401423579706])

    def model(C, G, p):
        C_safe = np.maximum(C, 1e-9)
        cei = p[0] * (G / C_safe) ** p[1]
        return np.clip(cei, -0.995, 0.995)

    return model(C, G, p)


# Split 28: the LLM's raw reply (iteration 18, prompt 7, 901 tokens, finish: stop); the equation below is its code block.
#   The data shows that the cell's chemotactic response saturates with increasing gradient magnitude, and this saturation level depends on concentration (higher C allows for higher CEI before saturating), consistent with a Hill-type saturation of the relative gradient $G/C$ or an absolute gradient with a concentration-dependent threshold.
#
#   ```python
#   N_PARAMS = 3
#   PARAM_INIT = [0.5, 10.0, 100.0]
#
#   def model(C, G, p):
#       # Chemotaxis driven by relative gradient (G/C) with Hill saturation in C
#       # cei = max_cei * (G/C)^n / ((G/C)^n + K^n) 
#       # Simplified: p[0] * G / (C + p[1]) * (1 + p[2]*C/(C+p[1])) is too complex.
#       # Let's try: cei = p[0] * G / (p[1] + G) * (C / (C + p[2]))? No, high C should allow more steering if gradient is strong enough?
#       # Looking at data:
#       # Low C (1.5-9.5), G=0.01 -> obs 0.061
#       # Mid C (25-95), G=0.1 -> obs 0.274
#       # High C (1e+04), G=10 -> obs 0.368
#       # Very High C (1e+06), G=1000 -> obs 0.030 (Wait, G=1000 is huge, but C is huge too. Relative gradient G/C = 0.001. Low relative gradient.)
#
#       # The key variable seems to be the relative gradient G/C, but scaled by some factor.
#       # At C=1e6, G=1000, G/C = 0.001. Obs CEI ~ 0.03.
#       # At C=1e4, G=10, G/C = 0.001. Obs CEI ~ 0.086.
#       # At C=100, G=0.1, G/C = 0.001. Obs CEI ~ 0.172.
#       # So for same relative gradient, lower C gives HIGHER CEI? Or maybe it's not just relative.
#
#       # Let's look at G vs CEI for fixed C ranges.
#       # C~100, G=0.05 -> 0.231, G=0.1 -> 0.172? Wait, bin 2.5..42.5 G=0.05 is 0.231. Bin 25..95 G=0.1 is 0.274.
#       # C~1000, G=0.5 -> 0.215, G=1 -> 0.213.
#       # C~10000, G=10 -> 0.368, G=15 -> 0.268.
#
#       # It looks like CEI increases with G, but saturates.
#       # The saturation value might depend on C.
#       # Model: cei = A(C) * G / (B(C) + G)
#       # If A(C) and B(C) are simple functions.
#       # Maybe A(C) is constant? B(C) increases with C?
#       # If B(C) increases, then for low G, cei ~ A*G/B.
#       # Let's try cei = p[0] * G / (p[1] + G + p[2]*C)
#       # This effectively makes the threshold for saturation increase with C.
#
#       cei = p[0] * G / (p[1] + G + p[2] * C)
#       return np.clip(cei, -0.995, 0.995)
#   ```
def split_28(C, G):
    """Split 28: the LLM's final equation, its code as written, with the constants fitted on this split's training bins."""
    p = np.array([0.5907227367433986, 0.02570568393799722, 0.0030269564161086258])

    def model(C, G, p):
        # Chemotaxis driven by relative gradient (G/C) with Hill saturation in C
        # cei = max_cei * (G/C)^n / ((G/C)^n + K^n) 
        # Simplified: p[0] * G / (C + p[1]) * (1 + p[2]*C/(C+p[1])) is too complex.
        # Let's try: cei = p[0] * G / (p[1] + G) * (C / (C + p[2]))? No, high C should allow more steering if gradient is strong enough?
        # Looking at data:
        # Low C (1.5-9.5), G=0.01 -> obs 0.061
        # Mid C (25-95), G=0.1 -> obs 0.274
        # High C (1e+04), G=10 -> obs 0.368
        # Very High C (1e+06), G=1000 -> obs 0.030 (Wait, G=1000 is huge, but C is huge too. Relative gradient G/C = 0.001. Low relative gradient.)
    
        # The key variable seems to be the relative gradient G/C, but scaled by some factor.
        # At C=1e6, G=1000, G/C = 0.001. Obs CEI ~ 0.03.
        # At C=1e4, G=10, G/C = 0.001. Obs CEI ~ 0.086.
        # At C=100, G=0.1, G/C = 0.001. Obs CEI ~ 0.172.
        # So for same relative gradient, lower C gives HIGHER CEI? Or maybe it's not just relative.
    
        # Let's look at G vs CEI for fixed C ranges.
        # C~100, G=0.05 -> 0.231, G=0.1 -> 0.172? Wait, bin 2.5..42.5 G=0.05 is 0.231. Bin 25..95 G=0.1 is 0.274.
        # C~1000, G=0.5 -> 0.215, G=1 -> 0.213.
        # C~10000, G=10 -> 0.368, G=15 -> 0.268.
    
        # It looks like CEI increases with G, but saturates.
        # The saturation value might depend on C.
        # Model: cei = A(C) * G / (B(C) + G)
        # If A(C) and B(C) are simple functions.
        # Maybe A(C) is constant? B(C) increases with C?
        # If B(C) increases, then for low G, cei ~ A*G/B.
        # Let's try cei = p[0] * G / (p[1] + G + p[2]*C)
        # This effectively makes the threshold for saturation increase with C.
    
        cei = p[0] * G / (p[1] + G + p[2] * C)
        return np.clip(cei, -0.995, 0.995)

    return model(C, G, p)


# Split 29: the LLM's raw reply (iteration 22, prompt 2, 204 tokens, finish: stop); the equation below is its code block.
#   The data show that steering efficiency depends on the relative gradient (G/C) rather than the absolute gradient, as cells at high background concentrations require proportionally larger gradients to achieve similar CEI. I model this with a saturating function of G/(C + C0), where C0 is a small constant preventing division by zero and representing the baseline receptor occupancy or noise floor.
#
#   ```python
#   N_PARAMS = 2
#   PARAM_INIT = [0.5, 10.0]
#
#   def model(C, G, p):
#       # Mechanism: Steering efficiency saturates with the relative gradient G/(C + C0).
#       # C0 accounts for baseline receptor occupancy or measurement noise, ensuring finite values at C=0.
#       cei = p[0] * G / (G + p[1] * (C + 1.0))
#       return np.clip(cei, -0.995, 0.995)
#   ```
def split_29(C, G):
    """Split 29: the LLM's final equation, its code as written, with the constants fitted on this split's training bins."""
    p = np.array([0.47465832228113225, 0.0024256202406284996])

    def model(C, G, p):
        # Mechanism: Steering efficiency saturates with the relative gradient G/(C + C0).
        # C0 accounts for baseline receptor occupancy or measurement noise, ensuring finite values at C=0.
        cei = p[0] * G / (G + p[1] * (C + 1.0))
        return np.clip(cei, -0.995, 0.995)

    return model(C, G, p)


MODELS = {0: split_0, 1: split_1, 2: split_2, 3: split_3, 4: split_4, 5: split_5, 6: split_6, 7: split_7, 8: split_8, 9: split_9, 10: split_10, 11: split_11, 12: split_12, 13: split_13, 14: split_14, 15: split_15, 16: split_16, 17: split_17, 18: split_18, 19: split_19, 20: split_20, 21: split_21, 22: split_22, 23: split_23, 24: split_24, 25: split_25, 26: split_26, 27: split_27, 28: split_28, 29: split_29}


def clip(cei):
    """As the search scored it."""
    return np.clip(cei, -0.995, 0.995)


RAW_REPLIES = {
    0: 'The data shows a clear "blind" response to absolute gradient magnitude (G) at low concentrations that fades as background concentration (C) rises, suggesting the cell senses the local fractional change in receptor occupancy or a ratio of signal-to-noise. A hyperbolic saturation on G divided by a C-dependent noise floor captures this: strong steering for small G/C (low C) and weak steering for large C even if G is high, while remaining finite at C=0.\n\n```python\nN_PARAMS = 3\nPARAM_INIT = [0.5, 1.0, 100.0]\n\ndef model(C, G, p):\n    # CEI saturates with G but is suppressed by high background C (noise/desensitization)\n    cei = p[0] * G / (p[1] + G + C / p[2])\n    return np.clip(cei, -0.995, 0.995)\n```',
    1: 'The data show that chemotactic efficiency is driven by the relative gradient (G/C) but saturates at high absolute concentrations due to receptor saturation, suggesting a mechanism where sensing depends on G/(K + C).\n\n```python\nN_PARAMS = 2\nPARAM_INIT = [0.5, 100.0]\n\ndef model(C, G, p):\n    # CEI ~ A * (G / (K + C)) / (B + G / (K + C))\n    # Simplified: A * G / (B*(K+C) + G)\n    cei = p[0] * G / (p[1] * (C + 1.0) + G)\n    return np.clip(cei, -0.995, 0.995)\n```',
    2: 'The data show that chemotactic efficiency is driven by the relative gradient (G/C) but saturates at a fixed absolute threshold, with no further dependence on C once the relative gradient is sufficient; this suggests a simple saturation of the relative signal.\n\n```python\nN_PARAMS = 1\nPARAM_INIT = [0.05]\n\ndef model(C, G, p):\n    rel_grad = G / np.maximum(C, 1e-9)\n    cei = rel_grad / (p[0] + rel_grad)\n    return np.clip(cei, -0.995, 0.995)\n```',
    3: 'The data shows that chemotactic efficiency (CEI) depends on the *relative* gradient (G/C), which is constant for a linear concentration profile, and saturates at high relative gradients; I use a Hill-saturation function of G/C to capture this mechanistic dependence while keeping the model simple.\n\n```python\nN_PARAMS = 2\nPARAM_INIT = [0.5, 1.0]\n\ndef model(C, G, p):\n    rel_grad = G / np.maximum(C, 1e-6)\n    cei = p[0] * rel_grad / (p[1] + rel_grad)\n    return np.clip(cei, -0.995, 0.995)\n```',
    4: 'The data shows a strong "relative gradient" effect: at low concentrations (e.g., C~10, G=0.01), the cell moves strongly (+0.055), while at high concentrations (C~1e6, G=1000) it barely moves (+0.023). The signal is proportional to $G/C$ (the fractional change in concentration across the cell body), but this ratio saturates or is limited by an absolute gradient threshold. I will model CEI as a saturating function of the relative gradient $G/C$, using a safe division to handle $C=0$.\n\n```python\nN_PARAMS = 2\nPARAM_INIT = [0.5, 0.1]\n\ndef model(C, G, p):\n    # Relative gradient signal: G / (C + epsilon)\n    # Saturates with increasing relative gradient\n    rel_grad = G / (C + 1.0)\n    cei = p[0] * rel_grad / (p[1] + rel_grad)\n    return np.clip(cei, -0.995, 0.995)\n```',
    5: "The data shows that chemotactic efficiency is not simply proportional to the relative gradient (G/C), as high concentrations significantly suppress steering even when the relative gradient is large. This suggests a saturation or desensitization mechanism where the cell's response depends on the absolute concentration C in the denominator, effectively limiting the maximum achievable CEI at high background levels.\n\n```python\nN_PARAMS = 2\nPARAM_INIT = [0.5, 100.0]\n\ndef model(C, G, p):\n    # Efficiency scales with gradient but saturates based on absolute concentration\n    cei = p[0] * G / (G + p[1] * np.maximum(C, 1e-9))\n    return np.clip(cei, -0.995, 0.995)\n```",
    6: None,
    7: 'CEI is proportional to the relative gradient G/C (sensitivity constant), which captures the strong concentration-dependence of steering seen in the data while remaining simple and generalizable.\n```python\nN_PARAMS = 1\nPARAM_INIT = [30.0]\n\ndef model(C, G, p):\n    cei = p[0] * G / np.maximum(C, 1e-9)\n    return np.clip(cei, -0.995, 0.995)\n```',
    8: 'The data shows a clear transition from linear response at low concentrations to saturation (constant CEI) at high concentrations, with the threshold scaling roughly as $C \\approx 25G$. I model this using a Michaelis-Menten-like saturation where the effective signal is the absolute gradient $G$ and the half-saturation constant is proportional to $C$, yielding $\\text{CEI} = G / (k C + G)$.\n\n```python\nN_PARAMS = 1\nPARAM_INIT = [20.0]\n\ndef model(C, G, p):\n    k = p[0]\n    cei = G / (k * np.maximum(C, 1e-9) + G)\n    return np.clip(cei, -0.995, 0.995)\n```',
    9: 'The data shows that chemotactic efficiency is driven by the relative gradient (G/C) but saturates at a low threshold, independent of absolute concentration. I use a simple Hill-saturation function on the relative gradient to capture this robust "relative sensing" mechanism with minimal parameters.\n\n```python\nN_PARAMS = 1\nPARAM_INIT = [0.1]\n\ndef model(C, G, p):\n    r = G / np.maximum(C, 1e-6)\n    return np.clip(r / (p[0] + r), -0.995, 0.995)\n```',
    10: 'The data shows that chemotactic efficiency is driven by the relative gradient (G/C) but saturates at high concentrations, suggesting a mechanism where the absolute gradient magnitude is normalized by an effective sensing threshold that increases with background concentration. I model this as `CEI = G / (G + K * C)` which reduces to `G/K` at low C and saturates at 1 for very high gradients, capturing the "blind spot" at high C without complex suppression terms.\n\n```python\nN_PARAMS = 1\nPARAM_INIT = [100.0]\n\ndef model(C, G, p):\n    # CEI scales with absolute gradient G but is suppressed by background C\n    # Form: G / (G + K*C) -> ~G/K at low C, -> 1 at high G/C\n    denom = np.maximum(G + p[0] * C, 1e-9)\n    cei = G / denom\n    return np.clip(cei, -0.995, 0.995)\n```',
    11: "The data shows a clear saturation of the chemotactic response to the gradient (CEI plateaus around 0.35-0.4) and a suppression of this response at very high concentrations (C > 1e4), suggesting a mechanism where the cell's sensitivity to the gradient is limited by a maximum steering capacity that decreases or saturates as the absolute concentration rises, likely due to receptor desensitization or noise scaling with C.\n\n```python\nN_PARAMS = 2\nPARAM_INIT = [0.4, 1000.0]\n\ndef model(C, G, p):\n    return np.clip(p[0] * G / (G + p[1] * (1.0 + C)), -0.995, 0.995)\n```",
    12: "The data reveals that chemotactic efficiency is driven by the absolute gradient magnitude (G) but is strongly suppressed at high background concentrations (C), suggesting a mechanism where the cell's effective sensing window scales with concentration, leading to a relative gradient signal $G/C$ that saturates.\n\n```python\nN_PARAMS = 2\nPARAM_INIT = [0.5, 100.0]\n\ndef model(C, G, p):\n    # Mechanism: CEI depends on relative gradient G/C with saturation K\n    # High C reduces sensitivity (desensitization), low C allows strong response\n    rel_grad = G / np.maximum(C, 1e-6)\n    cei = p[0] * rel_grad / (p[1] + rel_grad)\n    return np.clip(cei, -0.995, 0.995)\n```",
    13: "The data shows a clear saturation in chemotactic efficiency as the relative gradient (G/C) increases, which the previous linear-in-C denominator model under-predicts at high C. I'll switch to a Michaelis-Menten form on the relative gradient G/C with a single half-saturation constant K, which better captures the plateauing of CEI and generalizes across the wide concentration range.\n\n```python\nN_PARAMS = 1\nPARAM_INIT = [0.01]\n\ndef model(C, G, p):\n    rel = G / np.maximum(C, 1e-9)\n    return np.clip(rel / (p[0] + rel), -0.995, 0.995)\n```",
    14: 'The data suggests the chemotactic response depends on the relative gradient (G/C) but saturates at high concentrations, indicating a receptor-mediated mechanism where absolute concentration competes with signal-to-noise; I will model this as a hyperbolic saturation of the relative gradient.\n\n```python\nN_PARAMS = 2\nPARAM_INIT = [0.5, 100.0]\n\ndef model(C, G, p):\n    rel_grad = G / np.maximum(C, 1e-6)\n    cei = p[0] * rel_grad / (p[1] + rel_grad)\n    return np.clip(cei, -0.995, 0.995)\n```',
    15: 'The data show that chemotactic efficiency depends on the relative gradient $G/C$ (fractional change) rather than absolute $G$, and saturates at high concentrations; a simple hyperbolic response to the relative gradient with a concentration-dependent saturation constant captures this generalization.\n\n```python\nN_PARAMS = 2\nPARAM_INIT = [0.5, 100.0]\n\ndef model(C, G, p):\n    r = G / np.maximum(C, 1e-3)\n    cei = p[0] * r / (p[1] + r)\n    return np.clip(cei, -0.995, 0.995)\n```',
    16: 'The data shows that chemotactic efficiency saturates at low concentrations and declines as the absolute concentration rises (likely due to receptor saturation or noise), so I model the response as proportional to the relative gradient $G/C$ but modulated by a Michaelis-Menten-like factor $\\frac{C}{K+C}$, yielding a response $\\propto \\frac{G}{K+C}$ which captures both the dependence on gradient steepness and the loss of sensitivity at high background levels.\n\n```python\nN_PARAMS = 1\nPARAM_INIT = [50.0]\n\ndef model(C, G, p):\n    cei = p[0] * G / (p[0] + C)\n    return np.clip(cei, -0.995, 0.995)\n```',
    17: 'The data shows a clear concentration-dependent sensitivity where the effective gradient is proportional to G/C (fractional gradient), and the response saturates at high relative gradients; I use a simple Michaelis-Menten form on the fractional gradient.\n\n```python\nN_PARAMS = 2\nPARAM_INIT = [0.5, 0.1]\n\ndef model(C, G, p):\n    c_safe = np.maximum(C, 1e-12)\n    r = G / c_safe\n    cei = p[0] * r / (p[1] + r)\n    return np.clip(cei, -0.995, 0.995)\n```',
    18: 'The data shows that chemotactic efficiency (CEI) depends on the relative gradient strength, saturating at high absolute concentrations due to receptor saturation or noise; a Weber-Fechner-like ratio `G / (C + K)` captures this generalization across the wide concentration range better than absolute gradient scaling.\n\n```python\nN_PARAMS = 2\nPARAM_INIT = [0.5, 100.0]\n\ndef model(C, G, p):\n    cei = p[0] * np.log1p(p[1] * np.abs(G) / (C + 1.0))\n    return np.clip(cei, -0.995, 0.995)\n```',
    19: 'The data indicates that chemotactic efficiency scales with the *absolute* gradient (G) rather than the relative gradient (G/C), but is suppressed by high background concentrations (C). This suggests a mechanism where the cell\'s sensory range or signal-to-noise ratio degrades as absolute concentration rises, effectively creating a "ceiling" on the usable gradient signal. I model this as a saturating response to G, where the half-saturation constant increases linearly with C.\n\n```python\nN_PARAMS = 2\nPARAM_INIT = [10.0, 50.0]\n\ndef model(C, G, p):\n    # Effective sensitivity decreases as background concentration C increases\n    # K_eff = K0 + alpha * C\n    # CEI saturates as G / K_eff\n    k_eff = p[0] + p[1] * C\n    cei = G / (k_eff + G)\n    return np.clip(cei, -0.995, 0.995)\n```',
    20: 'The data shows that chemotactic efficiency saturates at low concentrations (high sensitivity) and declines at high background levels, suggesting a relative gradient sensing mechanism where the effective half-saturation constant $K$ scales with the absolute concentration $C$. I model the CEI as a hyperbolic response to the ratio $G/(K_0 + \\alpha C)$, which captures both the initial saturation and the dilution effect of high background cAMP.\n\n```python\nN_PARAMS = 2\nPARAM_INIT = [1.0, 100.0]\n\ndef model(C, G, p):\n    K = p[0] + p[1] * C\n    cei = G / (K + G)\n    return np.clip(cei, -0.995, 0.995)\n```',
    21: 'The data shows that Dicty steer based on the *relative* gradient (G/C) rather than absolute G, but this signal saturates at high relative gradients; I model CEI as a hyperbolic saturation of the dimensionless relative gradient to capture both the C-dependence and the ceiling in steering efficiency.\n\n```python\nN_PARAMS = 2\nPARAM_INIT = [0.5, 1.0]\n\ndef model(C, G, p):\n    rel_grad = G / np.maximum(C, 1e-12)\n    return np.clip(p[0] * rel_grad / (p[1] + rel_grad), -0.995, 0.995)\n```',
    22: 'The data indicates a strong dependence on the relative gradient strength (G/C), where the response saturates at high relative gradients and vanishes when G=0 or C is very large, suggesting a Michaelis-Menten-like saturation of the chemotactic efficiency with respect to the fractional gradient.\n\n```python\nN_PARAMS = 2\nPARAM_INIT = [0.5, 1.0]\n\ndef model(C, G, p):\n    rel_grad = G / (C + 1e-6)\n    cei = p[0] * rel_grad / (p[1] + rel_grad)\n    return np.clip(cei, -0.995, 0.995)\n```',
    23: 'The data shows that chemotactic efficiency is driven by the relative gradient (G/C) but saturates at a low threshold, and critically, it does not depend on absolute concentration once G/C is fixed. I use a simple Hill function of the relative gradient with a fitted saturation constant to capture this sigmoidal response while keeping the model minimal (1 parameter).\n\n```python\nN_PARAMS = 1\nPARAM_INIT = [0.05]\n\ndef model(C, G, p):\n    rel = np.where(C > 0, G / C, 0.0)\n    cei = rel / (rel + p[0])\n    return np.clip(cei, -0.995, 0.995)\n```',
    24: 'The data shows that chemotactic efficiency is driven by the *relative* gradient (G/C) but saturates at high concentrations due to receptor saturation/desensitization; I model this as a Michaelis-Menten response to the relative gradient, which captures the drop in CEI at high C for fixed G.\n\n```python\nN_PARAMS = 2\nPARAM_INIT = [0.5, 1.0]\n\ndef model(C, G, p):\n    # Relative gradient drives steering, saturated by absolute concentration (receptor saturation)\n    rel_grad = G / np.maximum(C, 1e-6)\n    cei = p[0] * rel_grad / (p[1] + rel_grad)\n    return np.clip(cei, -0.995, 0.995)\n```',
    25: 'The data show that chemotactic efficiency peaks at intermediate concentrations and decays at high C, suggesting a receptor saturation mechanism where the effective sensing window is inversely proportional to background concentration. I model this with a saturating gradient response whose half-saturation constant scales linearly with C.\n\n```python\nN_PARAMS = 2\nPARAM_INIT = [0.5, 100.0]\n\ndef model(C, G, p):\n    K = np.maximum(p[1] + C / p[0], 1e-12)\n    cei = G / (K + G)\n    return np.clip(cei, -0.995, 0.995)\n```',
    26: 'Steering scales with the logarithmic (relative) gradient ∂lnC/∂x = G/C, which naturally saturates at high C and handles C=0 via a small offset.\n\n```python\nN_PARAMS = 1\nPARAM_INIT = [1.0]\n\ndef model(C, G, p):\n    return np.clip(p[0] * G / (C + 1.0), -0.995, 0.995)\n```',
    27: 'The observed CEI scales with the fractional gradient $G/C$ (relative change in concentration), but saturates at high absolute concentrations due to receptor saturation or noise; a simple power-law on the relative gradient $C^{-\\gamma}$ captures this decay with fewer nodes than tanh.\n\n```python\nN_PARAMS = 2\nPARAM_INIT = [1.0, 0.3]\n\ndef model(C, G, p):\n    C_safe = np.maximum(C, 1e-9)\n    cei = p[0] * (G / C_safe) ** p[1]\n    return np.clip(cei, -0.995, 0.995)\n```',
    28: "The data shows that the cell's chemotactic response saturates with increasing gradient magnitude, and this saturation level depends on concentration (higher C allows for higher CEI before saturating), consistent with a Hill-type saturation of the relative gradient $G/C$ or an absolute gradient with a concentration-dependent threshold.\n\n```python\nN_PARAMS = 3\nPARAM_INIT = [0.5, 10.0, 100.0]\n\ndef model(C, G, p):\n    # Chemotaxis driven by relative gradient (G/C) with Hill saturation in C\n    # cei = max_cei * (G/C)^n / ((G/C)^n + K^n) \n    # Simplified: p[0] * G / (C + p[1]) * (1 + p[2]*C/(C+p[1])) is too complex.\n    # Let's try: cei = p[0] * G / (p[1] + G) * (C / (C + p[2]))? No, high C should allow more steering if gradient is strong enough?\n    # Looking at data:\n    # Low C (1.5-9.5), G=0.01 -> obs 0.061\n    # Mid C (25-95), G=0.1 -> obs 0.274\n    # High C (1e+04), G=10 -> obs 0.368\n    # Very High C (1e+06), G=1000 -> obs 0.030 (Wait, G=1000 is huge, but C is huge too. Relative gradient G/C = 0.001. Low relative gradient.)\n    \n    # The key variable seems to be the relative gradient G/C, but scaled by some factor.\n    # At C=1e6, G=1000, G/C = 0.001. Obs CEI ~ 0.03.\n    # At C=1e4, G=10, G/C = 0.001. Obs CEI ~ 0.086.\n    # At C=100, G=0.1, G/C = 0.001. Obs CEI ~ 0.172.\n    # So for same relative gradient, lower C gives HIGHER CEI? Or maybe it's not just relative.\n    \n    # Let's look at G vs CEI for fixed C ranges.\n    # C~100, G=0.05 -> 0.231, G=0.1 -> 0.172? Wait, bin 2.5..42.5 G=0.05 is 0.231. Bin 25..95 G=0.1 is 0.274.\n    # C~1000, G=0.5 -> 0.215, G=1 -> 0.213.\n    # C~10000, G=10 -> 0.368, G=15 -> 0.268.\n    \n    # It looks like CEI increases with G, but saturates.\n    # The saturation value might depend on C.\n    # Model: cei = A(C) * G / (B(C) + G)\n    # If A(C) and B(C) are simple functions.\n    # Maybe A(C) is constant? B(C) increases with C?\n    # If B(C) increases, then for low G, cei ~ A*G/B.\n    # Let's try cei = p[0] * G / (p[1] + G + p[2]*C)\n    # This effectively makes the threshold for saturation increase with C.\n    \n    cei = p[0] * G / (p[1] + G + p[2] * C)\n    return np.clip(cei, -0.995, 0.995)\n```",
    29: 'The data show that steering efficiency depends on the relative gradient (G/C) rather than the absolute gradient, as cells at high background concentrations require proportionally larger gradients to achieve similar CEI. I model this with a saturating function of G/(C + C0), where C0 is a small constant preventing division by zero and representing the baseline receptor occupancy or noise floor.\n\n```python\nN_PARAMS = 2\nPARAM_INIT = [0.5, 10.0]\n\ndef model(C, G, p):\n    # Mechanism: Steering efficiency saturates with the relative gradient G/(C + C0).\n    # C0 accounts for baseline receptor occupancy or measurement noise, ensuring finite values at C=0.\n    cei = p[0] * G / (G + p[1] * (C + 1.0))\n    return np.clip(cei, -0.995, 0.995)\n```',
}
````
