## Supplemental file 1 for "Understanding chemotaxis through AI-guided equation discovery from quantitative experimental data": S13_pysr_cei_complexity_penalty_x0_01.py

```
"""S13 Table as Python: PySR equations for CEI, complexity penalty ×0.01.

split_<r>(C, G) gives the predicted CEI of split r (30 splits: 0-29); C is the concentration in nM, G the
gradient in nM/um, both NumPy arrays (or numbers). Each function holds the program exactly as it was written,
called with its fitted constants p.
The search scored every prediction clipped to [-0.995, 0.995]; clip() below does the same.
"""
import math

import numpy as np


def split_0(C, G):
    """Split 0: the PySR's final equation, its code as written, with the constants fitted on this split's training bins."""
    p = np.array([-0.39089644848373784, -0.756071537261036, 0.00027435898920470723, 0.8195113318817788, 14.778247157610481, 234.08667695203985, 311.7053131859382])

    # PySR retracked30_cei_x0_01 on split 0 (rows in /home/dver/Documents/chemoeqmaster/chemoeqprimitive/data_retracked30, bins weighted equal): best hall-of-fame program by val score
    # score 0.093407 (val gain 0.093428 minus penalty), train gain 0.082000 bits/bin
    # 7 parameters, 144 syntax-tree nodes (chemoeq count)
    # equation (constants fitted on train): cei = tanh(G/(G/0.8195113318817788 + (C*G/((-0.756071537261036)*311.7053131859382) + C*(C*0.00027435898920470723*C/311.7053131859382 + G/(-0.756071537261036))/311.7053131859382 + C + G/(-0.756071537261036) - G*G/(-0.39089644848373784) + 14.778247157610481)/234.08667695203985))


    def model(C, G, p):
        return np.tanh(G/(G/p[3] + (C*G/(p[1]*p[6]) + C + C*(C**2*p[2]/p[6] + G/p[1])/p[6] - G**2/p[0] + G/p[1] + p[4])/p[5]))

    return model(C, G, p)


def split_1(C, G):
    """Split 1: the PySR's final equation, its code as written, with the constants fitted on this split's training bins."""
    p = np.array([0.0018366126971801444, 0.028618500747863842, 0.03415123874952219, 0.05124895719863695, 0.652075296679837, 0.7733632277564401, 1.137897461116073, 1.9797248329780235, 2.6126982361726165, 6.963892253696649e-06])

    # PySR retracked30_cei_x0_01 on split 1 (rows in /home/dver/Documents/chemoeqmaster/chemoeqprimitive/data_retracked30, bins weighted equal): best hall-of-fame program by val score
    # score 0.079009 (val gain 0.079034 minus penalty), train gain 0.093788 bits/bin
    # 10 parameters, 155 syntax-tree nodes (chemoeq count)
    # equation (constants fitted on train): cei = G*0.652075296679837/(G + (C + G*(G + G) + G*G)*0.0018366126971801444 + 0.05124895719863695*1.137897461116073 + (G + 1.9797248329780235)*(-C*(G + G) + C*(C*0.03415123874952219 - G - G - 1*2.6126982361726165) + G*(G + G) + 0.7733632277564401)*6.963892253696649e-6/(G + 0.028618500747863842))


    def model(C, G, p):
        return G*p[4]/(G + p[0]*(C + G*(G + G) + G*G) + p[3]*p[6] + p[9]*(G + p[7])*(-C*(G + G) + C*(C*p[2] - 2*G - p[8]) + G*(G + G) + p[5])/(G + p[1]))

    return model(C, G, p)


def split_2(C, G):
    """Split 2: the PySR's final equation, its code as written, with the constants fitted on this split's training bins."""
    p = np.array([0.019437594472302575, 0.06441192904620917, 0.6828141857489393, 316.06064817810295, 376.0585837764245])

    # PySR retracked30_cei_x0_01 on split 2 (rows in /home/dver/Documents/chemoeqmaster/chemoeqprimitive/data_retracked30, bins weighted equal): best hall-of-fame program by val score
    # score 0.071278 (val gain 0.071289 minus penalty), train gain 0.088403 bits/bin
    # 5 parameters, 66 syntax-tree nodes (chemoeq count)
    # equation (constants fitted on train): cei = G*0.6828141857489393/(G + (C*C*0.019437594472302575/316.06064817810295 + C + G*G)/376.0585837764245 + 0.06441192904620917)


    def model(C, G, p):
        return G*p[2]/(G + p[1] + (C**2*p[0]/p[3] + C + G*G)/p[4])

    return model(C, G, p)


def split_3(C, G):
    """Split 3: the PySR's final equation, its code as written, with the constants fitted on this split's training bins."""
    p = np.array([-0.47448261161706545, 0.005217918215555651, 0.29572242685587136, 0.5233723888019319, 0.8345257225534146, 63.87501120247145])

    # PySR retracked30_cei_x0_01 on split 3 (rows in /home/dver/Documents/chemoeqmaster/chemoeqprimitive/data_retracked30, bins weighted equal): best hall-of-fame program by val score
    # score 0.078153 (val gain 0.078170 minus penalty), train gain 0.080637 bits/bin
    # 6 parameters, 109 syntax-tree nodes (chemoeq count)
    # equation (constants fitted on train): cei = 0.5233723888019319*tanh(G*63.87501120247145/(G - (G - (C - (-0.005217918215555651*C*G + C*0.8345257225534146 - G/(G - 0.47448261161706545) - (0.29572242685587136 - 0.8345257225534146/(G - 1*0.29572242685587136)))))))


    def model(C, G, p):
        return p[3]*np.tanh(G*p[5]/(C*G*p[1] - C*p[4] + C + G/(G + p[0]) + p[2] - p[4]/(G - p[2])))

    return model(C, G, p)


def split_4(C, G):
    """Split 4: the PySR's final equation, its code as written, with the constants fitted on this split's training bins."""
    p = np.array([0.008332689783781154, 138.8492719547269, 19.01272468927054, 246.61747313070467, 53.6170614839189])

    # PySR retracked30_cei_x0_01 on split 4 (rows in /home/dver/Documents/chemoeqmaster/chemoeqprimitive/data_retracked30, bins weighted equal): best hall-of-fame program by val score
    # score 0.100147 (val gain 0.100159 minus penalty), train gain 0.086957 bits/bin
    # 5 parameters, 76 syntax-tree nodes (chemoeq count)
    # equation (constants fitted on train): cei = G/(G + (C + (C*C*C/(138.8492719547269*138.8492719547269*138.8492719547269) + (G + 53.6170614839189)*246.61747313070467*G)*0.008332689783781154 + 19.01272468927054)/246.61747313070467)


    def model(C, G, p):
        return G/(G + (C + p[0]*(C**3/p[1]**3 + G*p[3]*(G + p[4])) + p[2])/p[3])

    return model(C, G, p)


def split_5(C, G):
    """Split 5: the PySR's final equation, its code as written, with the constants fitted on this split's training bins."""
    p = np.array([-0.4486920779316929, -0.921849266180565, -21.407565722972322, 0.010142361508853547, 11.459038372337167, 16.83124091915379, 69.05749582137385, 93.72739688591925])

    # PySR retracked30_cei_x0_01 on split 5 (rows in /home/dver/Documents/chemoeqmaster/chemoeqprimitive/data_retracked30, bins weighted equal): best hall-of-fame program by val score
    # score 0.104798 (val gain 0.104822 minus penalty), train gain 0.073045 bits/bin
    # 8 parameters, 163 syntax-tree nodes (chemoeq count)
    # equation (constants fitted on train): cei = tanh((G + G)/(G + G + (C + G + G + (C + C)/(G - 21.407565722972322) + (G + G/(G + G - 0.4486920779316929))*(C/69.05749582137385 + G + 16.83124091915379) + (C + C + C + G)/(-21.407565722972322) - 1*(-0.921849266180565) + 11.459038372337167)/93.72739688591925) - 1*0.010142361508853547)


    def model(C, G, p):
        return -np.tanh(p[3] - (G + G)/(2*G + (C + 2*G - p[1] + p[4] + (C + C)/(G + p[2]) + (G + G/(2*G + p[0]))*(C/p[6] + G + p[5]) + (C + C + C + G)/p[2])/p[7]))

    return model(C, G, p)


def split_6(C, G):
    """Split 6: the PySR's final equation, its code as written, with the constants fitted on this split's training bins."""
    p = np.array([-3.201336368396389e-05, -6.696225500218988e-05, 0.0025185671352436615, 0.670576441170817, 23.203600967542336])

    # PySR retracked30_cei_x0_01 on split 6 (rows in /home/dver/Documents/chemoeqmaster/chemoeqprimitive/data_retracked30, bins weighted equal): best hall-of-fame program by val score
    # score 0.074972 (val gain 0.074985 minus penalty), train gain 0.098763 bits/bin
    # 5 parameters, 78 syntax-tree nodes (chemoeq count)
    # equation (constants fitted on train): cei = G*0.670576441170817/(G + (-(-3.201336368396389e-5)*C*(-(-6.696225500218988e-5)*C*C + C) + C + G*G + 23.203600967542336)*0.0025185671352436615)


    def model(C, G, p):
        return G*p[3]/(G + p[2]*(-C*p[0]*(-C**2*p[1] + C) + C + G*G + p[4]))

    return model(C, G, p)


def split_7(C, G):
    """Split 7: the PySR's final equation, its code as written, with the constants fitted on this split's training bins."""
    p = np.array([0.005388246757742033, 0.12194512291352924, 1.3939353648709945, 4.120360371404962e-05, 9.566792120010577e-05])

    # PySR retracked30_cei_x0_01 on split 7 (rows in /home/dver/Documents/chemoeqmaster/chemoeqprimitive/data_retracked30, bins weighted equal): best hall-of-fame program by val score
    # score 0.097656 (val gain 0.097668 minus penalty), train gain 0.078125 bits/bin
    # 5 parameters, 73 syntax-tree nodes (chemoeq count)
    # equation (constants fitted on train): cei = G*1.3939353648709945/(G + G + (C*C*C*4.120360371404962e-5*9.566792120010577e-5 + C + G*(G + G))*0.005388246757742033 + 0.12194512291352924)


    def model(C, G, p):
        return G*p[2]/(2*G + p[0]*(C**3*p[3]*p[4] + C + G*(G + G)) + p[1])

    return model(C, G, p)


def split_8(C, G):
    """Split 8: the PySR's final equation, its code as written, with the constants fitted on this split's training bins."""
    p = np.array([-0.002580260444270788, -0.025570287035827078, -12.885038585058593, 0.00334730761781662, 0.03151306150563978, 0.24984993538508582, 0.25041888217239205, 13.134945107376023])

    # PySR retracked30_cei_x0_01 on split 8 (rows in /home/dver/Documents/chemoeqmaster/chemoeqprimitive/data_retracked30, bins weighted equal): best hall-of-fame program by val score
    # score 0.111390 (val gain 0.111409 minus penalty), train gain 0.078008 bits/bin
    # 8 parameters, 113 syntax-tree nodes (chemoeq count)
    # equation (constants fitted on train): cei = -G/((-C + G/(-0.002580260444270788) - ((C*G + G)*0.03151306150563978 - (G*G*G/(0.24984993538508582 - G) - (C - 1*(-12.885038585058593))/(C + G - 1*0.25041888217239205)) + 13.134945107376023))*0.00334730761781662) - 0.025570287035827078


    def model(C, G, p):
        return -G/(p[3]*(-C + G**3/(-G + p[5]) + G/p[0] - p[4]*(C*G + G) - p[7] - (C - p[2])/(C + G - p[6]))) + p[1]

    return model(C, G, p)


def split_9(C, G):
    """Split 9: the PySR's final equation, its code as written, with the constants fitted on this split's training bins."""
    p = np.array([-0.3134975865651474, 0.23254332877012399, 0.40111684101508, 26.50743753195556, 278.9423592810937, 278.94251589551976, 279.22368212584314, 72.34350554583747])

    # PySR retracked30_cei_x0_01 on split 9 (rows in /home/dver/Documents/chemoeqmaster/chemoeqprimitive/data_retracked30, bins weighted equal): best hall-of-fame program by val score
    # score 0.080815 (val gain 0.080835 minus penalty), train gain 0.093280 bits/bin
    # 8 parameters, 119 syntax-tree nodes (chemoeq count)
    # equation (constants fitted on train): cei = G/(G + G + (C - 72.34350554583747*(G + G - 0.3134975865651474))/278.94251589551976 + ((C/278.9423592810937 + G)*C*C*0.40111684101508/(72.34350554583747*278.9423592810937) + C/(G - 1*0.23254332877012399))/(26.50743753195556*279.22368212584314))


    def model(C, G, p):
        return G/(2*G + (C - p[7]*(2*G + p[0]))/p[5] + (C**2*p[2]*(C/p[4] + G)/(p[4]*p[7]) + C/(G - p[1]))/(p[3]*p[6]))

    return model(C, G, p)


def split_10(C, G):
    """Split 10: the PySR's final equation, its code as written, with the constants fitted on this split's training bins."""
    p = np.array([-0.22326740291977026, -0.24178628231838759, 0.0019588756496246697, 0.008076736210876219, 0.009839942683531624, 0.6596785363633777, 33.06406036656069, 8.27246283509625e-05])

    # PySR retracked30_cei_x0_01 on split 10 (rows in /home/dver/Documents/chemoeqmaster/chemoeqprimitive/data_retracked30, bins weighted equal): best hall-of-fame program by val score
    # score 0.081622 (val gain 0.081640 minus penalty), train gain 0.085505 bits/bin
    # 8 parameters, 104 syntax-tree nodes (chemoeq count)
    # equation (constants fitted on train): cei = G*0.6596785363633777/(G + ((C + C/(G - 0.22326740291977026))*C*8.27246283509625e-5 + C + G*(G + G) + 33.06406036656069 + 0.008076736210876219/(((G - 0.24178628231838759)*0.009839942683531624)))*0.0019588756496246697)


    def model(C, G, p):
        return G*p[5]/(G + p[2]*(C*p[7]*(C + C/(G + p[0])) + C + G*(G + G) + p[3]/(p[4]*(G + p[1])) + p[6]))

    return model(C, G, p)


def split_11(C, G):
    """Split 11: the PySR's final equation, its code as written, with the constants fitted on this split's training bins."""
    p = np.array([-0.005750582622875403, -1.323304295769511, -27.455712511190477, -27.45578155370244, 0.2420368210897403, 0.5080552119588897, 15.670540599686095, 65.65121176599645])

    # PySR retracked30_cei_x0_01 on split 11 (rows in /home/dver/Documents/chemoeqmaster/chemoeqprimitive/data_retracked30, bins weighted equal): best hall-of-fame program by val score
    # score 0.084783 (val gain 0.084801 minus penalty), train gain 0.079993 bits/bin
    # 8 parameters, 101 syntax-tree nodes (chemoeq count)
    # equation (constants fitted on train): cei = tanh(G/(((G - (15.670540599686095 - (C*(-G - 27.455712511190477) - (-1)*27.45578155370244/(0.2420368210897403 - G))/65.65121176599645) - 1*(-1.323304295769511))*(-0.005750582622875403))))*0.5080552119588897


    def model(C, G, p):
        return p[5]*np.tanh(G/(p[0]*(G - p[1] - p[6] + (C*(-G + p[2]) - p[3]/(-G + p[4]))/p[7])))

    return model(C, G, p)


def split_12(C, G):
    """Split 12: the PySR's final equation, its code as written, with the constants fitted on this split's training bins."""
    p = np.array([-4.977512150080716, 0.038760097750600374, 0.44182142160083626, 0.5704604282319498, 3.1530853513220676e-05, 3.1595643680686174, 5.6717298283654605e-05, 911.0001089859359])

    # PySR retracked30_cei_x0_01 on split 12 (rows in /home/dver/Documents/chemoeqmaster/chemoeqprimitive/data_retracked30, bins weighted equal): best hall-of-fame program by val score
    # score 0.094640 (val gain 0.094659 minus penalty), train gain 0.079423 bits/bin
    # 8 parameters, 105 syntax-tree nodes (chemoeq count)
    # equation (constants fitted on train): cei = exp((-3.1530853513220676e-5*C*C + G - 4.977512150080716)/(C - 1*0.44182142160083626))*exp((-C + G - 1*3.1595643680686174)/(C*0.038760097750600374 + G*911.0001089859359 + 5.6717298283654605e-5))*0.5704604282319498


    def model(C, G, p):
        return p[3]*np.exp((-C**2*p[4] + G + p[0])/(C - p[2]))*np.exp((-C + G - p[5])/(C*p[1] + G*p[7] + p[6]))

    return model(C, G, p)


def split_13(C, G):
    """Split 13: the PySR's final equation, its code as written, with the constants fitted on this split's training bins."""
    p = np.array([-0.010645520631529189, -0.14233827224365928, -93.93622300052354, 0.006656486616471482, 0.010645520631529189, 0.01080109664190368, 0.27334030873889154, 4.684623947357683e-07])

    # PySR retracked30_cei_x0_01 on split 13 (rows in /home/dver/Documents/chemoeqmaster/chemoeqprimitive/data_retracked30, bins weighted equal): best hall-of-fame program by val score
    # score 0.075232 (val gain 0.075252 minus penalty), train gain 0.091996 bits/bin
    # 8 parameters, 124 syntax-tree nodes (chemoeq count)
    # equation (constants fitted on train): cei = 2*G/(4.6846239473576829e-7*C**2 + 0.0066564866164714816*C + 0.01064552063152919*G**2 + 3*G - 0.01064552063152919*(2*G - 93.93622300052354)/(C - 0.14233827224365929) + 0.01064552063152919*(0.01080109664190368*C + G)/(0.27334030873889154 - G))


    def model(C, G, p):
        return 2*G/(C**2*p[7] + C*p[3] + G**2*p[4] + 3*G + p[0]*(2*G + p[2])/(C + p[1]) + p[4]*(C*p[5] + G)/(-G + p[6]))

    return model(C, G, p)


def split_14(C, G):
    """Split 14: the PySR's final equation, its code as written, with the constants fitted on this split's training bins."""
    p = np.array([-0.2594970552156606, 0.019901732373800777, 0.19275896165312356, 0.2353438174243243, 0.7081781081243733, 5.093947258051077, 86.03648814933416, 96.22755794565204])

    # PySR retracked30_cei_x0_01 on split 14 (rows in /home/dver/Documents/chemoeqmaster/chemoeqprimitive/data_retracked30, bins weighted equal): best hall-of-fame program by val score
    # score 0.101019 (val gain 0.101037 minus penalty), train gain 0.086295 bits/bin
    # 8 parameters, 100 syntax-tree nodes (chemoeq count)
    # equation (constants fitted on train): cei = G*0.7081781081243733/(G + (G*(-0.2353438174243243*C + C)/96.22755794565204 - G/(G - 0.2594970552156606) + (C - G)*0.19275896165312356 + 5.093947258051077)/86.03648814933416) - 1*0.019901732373800777


    def model(C, G, p):
        return G*p[4]/(G + (-G/(G + p[0]) + G*(-C*p[3] + C)/p[7] + p[2]*(C - G) + p[5])/p[6]) - p[1]

    return model(C, G, p)


def split_15(C, G):
    """Split 15: the PySR's final equation, its code as written, with the constants fitted on this split's training bins."""
    p = np.array([-0.0939079558740414, 0.003570765599983838, 0.09941809618168833, 0.8832545772074467, 2.8954042051209584e-09])

    # PySR retracked30_cei_x0_01 on split 15 (rows in /home/dver/Documents/chemoeqmaster/chemoeqprimitive/data_retracked30, bins weighted equal): best hall-of-fame program by val score
    # score 0.085545 (val gain 0.085563 minus penalty), train gain 0.093863 bits/bin
    # 5 parameters, 130 syntax-tree nodes (chemoeq count)
    # equation (constants fitted on train): cei = tanh(G*0.8832545772074467/(G + (C*C*2.8954042051209584e-9*C + C + G*(G + G + G) + 0.8832545772074467/(G*(G + G)*(G*G + G) + G*G - 0.0939079558740414))*0.003570765599983838 + 0.09941809618168833))


    def model(C, G, p):
        return np.tanh(G*p[3]/(G + p[1]*(C**3*p[4] + C + G*(G + G + G) + p[3]/(G*(G + G)*(G*G + G) + G*G + p[0])) + p[2]))

    return model(C, G, p)


def split_16(C, G):
    """Split 16: the PySR's final equation, its code as written, with the constants fitted on this split's training bins."""
    p = np.array([-0.0214648703947267, -0.09992898237499588, -0.5213732409615052, -0.5307979692567344, 0.013943297484816937, 0.07090644065365664, 0.26291671892647245, 0.2644256716710899, 1.028700713820884])

    # PySR retracked30_cei_x0_01 on split 16 (rows in /home/dver/Documents/chemoeqmaster/chemoeqprimitive/data_retracked30, bins weighted equal): best hall-of-fame program by val score
    # score 0.084880 (val gain 0.084903 minus penalty), train gain 0.091671 bits/bin
    # 9 parameters, 136 syntax-tree nodes (chemoeq count)
    # equation (constants fitted on train): cei = tanh(G/((-0.09992898237499588)*(-G - G - G/(-G*G - G + 0.26291671892647245) + (G*C*0.07090644065365664 + C + C)*0.013943297484816937 + 1.028700713820884 - 0.0214648703947267/((0.2644256716710899 - G)*(-G + G - 1*(-0.5307979692567344))))))*(-0.5213732409615052)


    def model(C, G, p):
        return p[2]*np.tanh(G/(p[1]*(-2*G - G/(-G - G*G + p[6]) - p[0]/(p[3]*(-G + p[7])) + p[4]*(C*G*p[5] + 2*C) + p[8])))

    return model(C, G, p)


def split_17(C, G):
    """Split 17: the PySR's final equation, its code as written, with the constants fitted on this split's training bins."""
    p = np.array([0.10723214642566409, 0.6895504887876354, 10.524744943296417, 14.729259705411467])

    # PySR retracked30_cei_x0_01 on split 17 (rows in /home/dver/Documents/chemoeqmaster/chemoeqprimitive/data_retracked30, bins weighted equal): best hall-of-fame program by val score
    # score 0.096490 (val gain 0.096504 minus penalty), train gain 0.080102 bits/bin
    # 4 parameters, 105 syntax-tree nodes (chemoeq count)
    # equation (constants fitted on train): cei = G/(0.10723214642566409 - (-G/0.6895504887876354 + (-C + G - (G*G/0.6895504887876354 - (C - (G - (C - (-C/10.524744943296417 + G)*(-C/10.524744943296417 + G)/14.729259705411467)))/10.524744943296417))/(14.729259705411467*14.729259705411467)))


    def model(C, G, p):
        return G/(G/p[1] + p[0] - (-C - G**2/p[1] + G + (2*C - G - (-C/p[2] + G)**2/p[3])/p[2])/p[3]**2)

    return model(C, G, p)


def split_18(C, G):
    """Split 18: the PySR's final equation, its code as written, with the constants fitted on this split's training bins."""
    p = np.array([-0.028542931570751412, -1.125870214330364, -2.5862445059327746, 0.5333165471270304, 0.9702913440636728, 18.932325423297602])

    # PySR retracked30_cei_x0_01 on split 18 (rows in /home/dver/Documents/chemoeqmaster/chemoeqprimitive/data_retracked30, bins weighted equal): best hall-of-fame program by val score
    # score 0.066628 (val gain 0.066645 minus penalty), train gain 0.095597 bits/bin
    # 6 parameters, 109 syntax-tree nodes (chemoeq count)
    # equation (constants fitted on train): cei = tanh(G/((((-(-0.028542931570751412)*C*G + C - G/(G - (-1.125870214330364)*G - 1*0.5333165471270304) - 2.5862445059327746)/18.932325423297602 + 0.9702913440636728)/18.932325423297602)))*0.5333165471270304


    def model(C, G, p):
        return p[3]*np.tanh(G*p[5]/(p[4] + (-C*G*p[0] + C - G/(-G*p[1] + G - p[3]) + p[2])/p[5]))

    return model(C, G, p)


def split_19(C, G):
    """Split 19: the PySR's final equation, its code as written, with the constants fitted on this split's training bins."""
    p = np.array([-0.0136679457497553, 0.0027860093701499258, 0.5290376778872674, 0.6057518859558715, 23.586847845262817, 3.635294823713301e-05, 3.7357213247656934e-05, 7.84371558139431e-05])

    # PySR retracked30_cei_x0_01 on split 19 (rows in /home/dver/Documents/chemoeqmaster/chemoeqprimitive/data_retracked30, bins weighted equal): best hall-of-fame program by val score
    # score 0.104466 (val gain 0.104487 minus penalty), train gain 0.074322 bits/bin
    # 8 parameters, 126 syntax-tree nodes (chemoeq count)
    # equation (constants fitted on train): cei = (G*7.84371558139431e-5 + tanh(G/(((C*3.635294823713301e-5*(C + C)*C*3.7357213247656934e-5 + C + G*(-C + C + G + G)/0.6057518859558715 + 23.586847845262817)*0.0027860093701499258)) - 0.0136679457497553))*0.5290376778872674


    def model(C, G, p):
        return p[2]*(G*p[7] + np.tanh(G/(p[1]*(C**2*p[5]*p[6]*(C + C) + C + G*(-C + C + G + G)/p[3] + p[4])) + p[0]))

    return model(C, G, p)


def split_20(C, G):
    """Split 20: the PySR's final equation, its code as written, with the constants fitted on this split's training bins."""
    p = np.array([-0.056782458897813595, 0.0032400165041400874, 0.01963935776504562, 0.0802264945032761, 3.063793095314643e-05, 9.275630397737585e-05])

    # PySR retracked30_cei_x0_01 on split 20 (rows in /home/dver/Documents/chemoeqmaster/chemoeqprimitive/data_retracked30, bins weighted equal): best hall-of-fame program by val score
    # score 0.072719 (val gain 0.072743 minus penalty), train gain 0.098335 bits/bin
    # 6 parameters, 186 syntax-tree nodes (chemoeq count)
    # equation (constants fitted on train): cei = tanh(G/(G + (C*(C - G - (G + G + G + G))*9.275630397737585e-5 + C + G*(G + G) - G + G + G/0.01963935776504562 + (G + G + (C*(G + G + G + G + G + G) + G)*(C - G*(G + G + G))*3.063793095314643e-5)/(G*G - 0.056782458897813595))*0.0032400165041400874 + 0.0802264945032761))


    def model(C, G, p):
        return np.tanh(G/(G + p[1]*(C*p[5]*(C - G - (G + G + G + G)) + C + G*(G + G) + G/p[2] + (2*G + p[4]*(C - G*(G + G + G))*(C*(G + G + G + G + G + G) + G))/(G*G + p[0])) + p[3]))

    return model(C, G, p)


def split_21(C, G):
    """Split 21: the PySR's final equation, its code as written, with the constants fitted on this split's training bins."""
    p = np.array([-0.003931666819053765, 0.0038684472362454504, 0.0038684472362454517, 0.07902746788869101, 1.417412659761166, 8.673611307607016e-12, 9.16510421174998e-12])

    # PySR retracked30_cei_x0_01 on split 21 (rows in /home/dver/Documents/chemoeqmaster/chemoeqprimitive/data_retracked30, bins weighted equal): best hall-of-fame program by val score
    # score 0.087917 (val gain 0.087939 minus penalty), train gain 0.081006 bits/bin
    # 7 parameters, 151 syntax-tree nodes (chemoeq count)
    # equation (constants fitted on train): cei = G/((C*C + C)*(C + C)*9.16510421174998e-12 + (G + 0.07902746788869101)*1.417412659761166 + (C + G*(G + G + G - 1*8.673611307607016e-12) - G - (G*(-G + G + G) + G + G - 0.0038684472362454504*(-C*G - G*(C + C) - G + G)) - 0.003931666819053765)*0.0038684472362454517)


    def model(C, G, p):
        return G/(p[2]*(C + G*(3*G - p[5]) - G*(-G + G + G) - 3*G + p[0] + p[1]*(-C*G - G*(C + C) - G + G)) + p[4]*(G + p[3]) + p[6]*(C + C)*(C*C + C))

    return model(C, G, p)


def split_22(C, G):
    """Split 22: the PySR's final equation, its code as written, with the constants fitted on this split's training bins."""
    p = np.array([-11.820265861049448, 17.61902659794374, 187.0905704716932, 198.91083633274266, 216.59658111982426, 78.19168969733482])

    # PySR retracked30_cei_x0_01 on split 22 (rows in /home/dver/Documents/chemoeqmaster/chemoeqprimitive/data_retracked30, bins weighted equal): best hall-of-fame program by val score
    # score 0.099414 (val gain 0.099431 minus penalty), train gain 0.087898 bits/bin
    # 6 parameters, 115 syntax-tree nodes (chemoeq count)
    # equation (constants fitted on train): cei = tanh(G/(((C*(C*C/(78.19168969733482*(G + 187.0905704716932)*(G + 198.91083633274266)) - 11.820265861049448)/78.19168969733482 + C + G*(G + G + 216.59658111982426) + 17.61902659794374)/198.91083633274266)))


    def model(C, G, p):
        return np.tanh(G*p[3]/(C + C*(C**2/(p[5]*(G + p[2])*(G + p[3])) + p[0])/p[5] + G*(2*G + p[4]) + p[1]))

    return model(C, G, p)


def split_23(C, G):
    """Split 23: the PySR's final equation, its code as written, with the constants fitted on this split's training bins."""
    p = np.array([0.004467164434730067, 1.5153218782634181, 12.53506275146629, 2.4620315387361105e-09])

    # PySR retracked30_cei_x0_01 on split 23 (rows in /home/dver/Documents/chemoeqmaster/chemoeqprimitive/data_retracked30, bins weighted equal): best hall-of-fame program by val score
    # score 0.093584 (val gain 0.093598 minus penalty), train gain 0.087378 bits/bin
    # 4 parameters, 107 syntax-tree nodes (chemoeq count)
    # equation (constants fitted on train): cei = tanh(G/((G/(C + G + 1.5153218782634181) + 0.004467164434730067)*((-C + C*C + G + G)*C*2.4620315387361105e-9 + C + G + G*G + 12.53506275146629)))


    def model(C, G, p):
        return np.tanh(G/((G/(C + G + p[1]) + p[0])*(C*p[3]*(-C + C*C + G + G) + C + G + G*G + p[2])))

    return model(C, G, p)


def split_24(C, G):
    """Split 24: the PySR's final equation, its code as written, with the constants fitted on this split's training bins."""
    p = np.array([0.06546017143525423, 0.539445148863813, 0.6727766628883333, 1.0042994330520816, 1.0168551758652125])

    # PySR retracked30_cei_x0_01 on split 24 (rows in /home/dver/Documents/chemoeqmaster/chemoeqprimitive/data_retracked30, bins weighted equal): best hall-of-fame program by val score
    # score 0.079064 (val gain 0.079080 minus penalty), train gain 0.086285 bits/bin
    # 5 parameters, 103 syntax-tree nodes (chemoeq count)
    # equation (constants fitted on train): cei = tanh(G/((C - (C - 1*0.06546017143525423)/1.0042994330520816)*((0.6727766628883333 + 1.0168551758652125/(C - 1*0.539445148863813))*(G + G + G + 1.0168551758652125) - (G + G))))*0.539445148863813


    def model(C, G, p):
        return p[1]*np.tanh(G/((C - (C - p[0])/p[3])*(-(G + G) + (3*G + p[4])*(p[2] + p[4]/(C - p[1])))))

    return model(C, G, p)


def split_25(C, G):
    """Split 25: the PySR's final equation, its code as written, with the constants fitted on this split's training bins."""
    p = np.array([0.22648647183331191, 176.1578160035979, 176.15781600362325, 176.15788898376087, 176.15788898376283, 18.90462813911491, 217.3483453365445, 217.357045840258, 434.6961106254094])

    # PySR retracked30_cei_x0_01 on split 25 (rows in /home/dver/Documents/chemoeqmaster/chemoeqprimitive/data_retracked30, bins weighted equal): best hall-of-fame program by val score
    # score 0.091848 (val gain 0.091871 minus penalty), train gain 0.072891 bits/bin
    # 9 parameters, 133 syntax-tree nodes (chemoeq count)
    # equation (constants fitted on train): cei = tanh(G/(G + (C + G*G + G*G + 18.90462813911491 + (C*(C*C*C/(176.15788898376087*176.15788898376283*217.3483453365445) + G + 434.6961106254094)/(176.1578160035979*176.15781600362325) + G + G)/(G - 1*0.22648647183331191))/217.357045840258))


    def model(C, G, p):
        return np.tanh(G/(G + (C + 2*G*G + p[5] + (C*(C**3/(p[3]*p[4]*p[6]) + G + p[8])/(p[1]*p[2]) + 2*G)/(G - p[0]))/p[7]))

    return model(C, G, p)


def split_26(C, G):
    """Split 26: the PySR's final equation, its code as written, with the constants fitted on this split's training bins."""
    p = np.array([-0.3681871605116535, 0.001552504501119276, 0.0015525045011192875, 0.0024860632200487216, 0.5219256865808541, 1.2094857167341735, 1.2807794363469296, 10.158999753195934, 20.318935454546587, 62.23164048530397])

    # PySR retracked30_cei_x0_01 on split 26 (rows in /home/dver/Documents/chemoeqmaster/chemoeqprimitive/data_retracked30, bins weighted equal): best hall-of-fame program by val score
    # score 0.077026 (val gain 0.077049 minus penalty), train gain 0.093107 bits/bin
    # 10 parameters, 132 syntax-tree nodes (chemoeq count)
    # equation (constants fitted on train): cei = tanh(G*62.23164048530397/(-C + (C*0.0015525045011192875*(C + C)*0.001552504501119276 + C*(G - 1*20.318935454546587)*0.0024860632200487216 + C + 1.2807794363469296/(G + G - 0.3681871605116535))*1.2094857167341735 + 10.158999753195934))*0.5219256865808541


    def model(C, G, p):
        return p[4]*np.tanh(G*p[9]/(-C + p[5]*(C*p[1]*p[2]*(C + C) + C*p[3]*(G - p[8]) + C + p[6]/(2*G + p[0])) + p[7]))

    return model(C, G, p)


def split_27(C, G):
    """Split 27: the PySR's final equation, its code as written, with the constants fitted on this split's training bins."""
    p = np.array([0.018999755906263866, 0.02725142723319292, 0.04162150724900001, 0.07018165127651793, 0.10122860883798175, 0.2479743391999768, 0.5477585089702343, 0.8383126056961028])

    # PySR retracked30_cei_x0_01 on split 27 (rows in /home/dver/Documents/chemoeqmaster/chemoeqprimitive/data_retracked30, bins weighted equal): best hall-of-fame program by val score
    # score 0.098638 (val gain 0.098657 minus penalty), train gain 0.083694 bits/bin
    # 8 parameters, 113 syntax-tree nodes (chemoeq count)
    # equation (constants fitted on train): cei = tanh(G*(G + 0.018999755906263866)/(0.04162150724900001*0.07018165127651793*(G*(C*G*0.02725142723319292 + C + G/(G - 1*0.2479743391999768)) + G/0.10122860883798175 + 0.8383126056961028)))*0.5477585089702343


    def model(C, G, p):
        return p[6]*np.tanh(G*(G + p[0])/(p[2]*p[3]*(G*(C*G*p[1] + C + G/(G - p[5])) + G/p[4] + p[7])))

    return model(C, G, p)


def split_28(C, G):
    """Split 28: the PySR's final equation, its code as written, with the constants fitted on this split's training bins."""
    p = np.array([-0.02041558687563635, 0.004844203564579252, 0.009453620751964643, 0.016563410547820574, 2.496379404167653e-09])

    # PySR retracked30_cei_x0_01 on split 28 (rows in /home/dver/Documents/chemoeqmaster/chemoeqprimitive/data_retracked30, bins weighted equal): best hall-of-fame program by val score
    # score 0.083385 (val gain 0.083405 minus penalty), train gain 0.084172 bits/bin
    # 5 parameters, 147 syntax-tree nodes (chemoeq count)
    # equation (constants fitted on train): cei = tanh(G/(G + (2.496379404167653e-9*C*C*C + C + G*(G + G) - G - (G + G) - (G + G + G))*0.004844203564579252 - 1*(-0.02041558687563635) + ((G + G)*(G + G)*(G + G + G) + 0.009453620751964643)/(C*G + 0.016563410547820574)))


    def model(C, G, p):
        return np.tanh(G/(G - p[0] + p[1]*(C**3*p[4] + C + G*(G + G) - G - (G + G) - (G + G + G)) + (p[2] + (G + G)*(G + G)*(G + G + G))/(C*G + p[3])))

    return model(C, G, p)


def split_29(C, G):
    """Split 29: the PySR's final equation, its code as written, with the constants fitted on this split's training bins."""
    p = np.array([-0.0064702586042886985, 0.0035056448191323215, 0.08813419744365922, 0.8867691961450345, 3.451956026365138e-09])

    # PySR retracked30_cei_x0_01 on split 29 (rows in /home/dver/Documents/chemoeqmaster/chemoeqprimitive/data_retracked30, bins weighted equal): best hall-of-fame program by val score
    # score 0.123035 (val gain 0.123048 minus penalty), train gain 0.073933 bits/bin
    # 5 parameters, 86 syntax-tree nodes (chemoeq count)
    # equation (constants fitted on train): cei = tanh(G/(G + (C*C*3.451956026365138e-9*C + C + G*G + G*G)*0.0035056448191323215 + 0.08813419744365922))*0.8867691961450345 - 0.0064702586042886985


    def model(C, G, p):
        return p[0] + p[3]*np.tanh(G/(G + p[1]*(C**3*p[4] + C + 2*G*G) + p[2]))

    return model(C, G, p)


MODELS = {0: split_0, 1: split_1, 2: split_2, 3: split_3, 4: split_4, 5: split_5, 6: split_6, 7: split_7, 8: split_8, 9: split_9, 10: split_10, 11: split_11, 12: split_12, 13: split_13, 14: split_14, 15: split_15, 16: split_16, 17: split_17, 18: split_18, 19: split_19, 20: split_20, 21: split_21, 22: split_22, 23: split_23, 24: split_24, 25: split_25, 26: split_26, 27: split_27, 28: split_28, 29: split_29}


def clip(cei):
    """As the search scored it."""
    return np.clip(cei, -0.995, 0.995)
```
