## Supplemental file 1 for "Understanding chemotaxis through AI-guided equation discovery from quantitative experimental data": S14_pysr_cei_complexity_penalty_x0_1.py

```
"""S14 Table as Python: PySR equations for CEI, complexity penalty ×0.1.

split_<r>(C, G) gives the predicted CEI of split r (30 splits: 0-29); C is the concentration in nM, G the
gradient in nM/um, both NumPy arrays (or numbers). Each function holds the program exactly as it was written,
called with its fitted constants p.
The search scored every prediction clipped to [-0.995, 0.995]; clip() below does the same.
"""
import math

import numpy as np


def split_0(C, G):
    """Split 0: the PySR's final equation, its code as written, with the constants fitted on this split's training bins."""
    p = np.array([-0.009602864850616193, 0.00038714138263928937, 0.0023793433440596726, 0.041154033542901466, 0.5030545871165859, 0.5724051034642363, 330.34486432722, 330.34492116607464])

    # PySR retracked30_cei_x0_1 on split 0 (rows in /home/dver/Documents/chemoeqmaster/chemoeqprimitive/data_retracked30, bins weighted equal): best hall-of-fame program by val score
    # score 0.093657 (val gain 0.093875 minus penalty), train gain 0.083050 bits/bin
    # 8 parameters, 138 syntax-tree nodes (chemoeq count)
    # equation (constants fitted on train): cei = tanh(G/((C + G*(C*C*0.00038714138263928937 + (G + G + G + G)/0.0023793433440596726)/(G + G + 330.34486432722) + G + G + G + G/(0.5030545871165859 - (G + G)))/330.34492116607464 + 0.04115403354290147))*0.5724051034642363 - 0.009602864850616193


    def model(C, G, p):
        return p[0] + p[5]*np.tanh(G/(p[3] + (C + 3*G + G/(p[4] - (G + G)) + G*(C**2*p[1] + (G + G + G + G)/p[2])/(2*G + p[6]))/p[7]))

    return model(C, G, p)


def split_1(C, G):
    """Split 1: the PySR's final equation, its code as written, with the constants fitted on this split's training bins."""
    p = np.array([0.0033294334418102907, 0.008181086457760537, 0.8553485522322769, 6.693017562935284e-05])

    # PySR retracked30_cei_x0_1 on split 1 (rows in /home/dver/Documents/chemoeqmaster/chemoeqprimitive/data_retracked30, bins weighted equal): best hall-of-fame program by val score
    # score 0.081225 (val gain 0.081391 minus penalty), train gain 0.094411 bits/bin
    # 4 parameters, 126 syntax-tree nodes (chemoeq count)
    # equation (constants fitted on train): cei = tanh(G/(G + (C*6.693017562935284e-5*C + C + G*(G + G) + (G + 0.8553485522322769)/((C - (C*(G + G + G + G) + G))*0.008181086457760537 + 0.008181086457760537))*0.0033294334418102907))*0.8553485522322769


    def model(C, G, p):
        return p[2]*np.tanh(G/(G + p[0]*(C**2*p[3] + C + G*(G + G) + (G + p[2])/(p[1]*(C - (C*(G + G + G + G) + G)) + p[1]))))

    return model(C, G, p)


def split_2(C, G):
    """Split 2: the PySR's final equation, its code as written, with the constants fitted on this split's training bins."""
    p = np.array([-0.014441767887494487, 249.70448069695374, 26.856377224348524, 27.59368513646029, 32.44786072181854])

    # PySR retracked30_cei_x0_1 on split 2 (rows in /home/dver/Documents/chemoeqmaster/chemoeqprimitive/data_retracked30, bins weighted equal): best hall-of-fame program by val score
    # score 0.070128 (val gain 0.070258 minus penalty), train gain 0.087716 bits/bin
    # 5 parameters, 80 syntax-tree nodes (chemoeq count)
    # equation (constants fitted on train): cei = tanh(G/(G + (C*G/32.44786072181854 + C + G*27.59368513646029 + 26.856377224348524)/249.70448069695374)) - 0.014441767887494487


    def model(C, G, p):
        return p[0] + np.tanh(G/(G + (C*G/p[4] + C + G*p[3] + p[2])/p[1]))

    return model(C, G, p)


def split_3(C, G):
    """Split 3: the PySR's final equation, its code as written, with the constants fitted on this split's training bins."""
    p = np.array([0.013596740297180282, 0.2237320599028766, 1.1941027404037792e-06, 2.833611186107039, 4.82854003215749])

    # PySR retracked30_cei_x0_1 on split 3 (rows in /home/dver/Documents/chemoeqmaster/chemoeqprimitive/data_retracked30, bins weighted equal): best hall-of-fame program by val score
    # score 0.077487 (val gain 0.077629 minus penalty), train gain 0.080668 bits/bin
    # 5 parameters, 92 syntax-tree nodes (chemoeq count)
    # equation (constants fitted on train): cei = 3*G/(1.1941027404037793e-6*C*(C - 2*G) + 0.013596740297180282*C/log(G + 2.833611186107039) + 0.013596740297180282*G**2 + 4.8285400321574904*G + 0.22373205990287658)


    def model(C, G, p):
        return 3*G/(C*p[0]/np.log(G + p[3]) + C*p[2]*(C - 2*G) + G**2*p[0] + G*p[4] + p[1])

    return model(C, G, p)


def split_4(C, G):
    """Split 4: the PySR's final equation, its code as written, with the constants fitted on this split's training bins."""
    p = np.array([0.0036362378066039716, 132.22852221090957, 24.073130887575232, 3.1899313698354226e-09])

    # PySR retracked30_cei_x0_1 on split 4 (rows in /home/dver/Documents/chemoeqmaster/chemoeqprimitive/data_retracked30, bins weighted equal): best hall-of-fame program by val score
    # score 0.100378 (val gain 0.100480 minus penalty), train gain 0.086899 bits/bin
    # 4 parameters, 62 syntax-tree nodes (chemoeq count)
    # equation (constants fitted on train): cei = G/(G + (C*C*C*3.1899313698354226e-9 + C + G*(G + G + 132.22852221090957) + 24.07313088757523)*0.0036362378066039716)


    def model(C, G, p):
        return G/(G + p[0]*(C**3*p[3] + C + G*(2*G + p[1]) + p[2]))

    return model(C, G, p)


def split_5(C, G):
    """Split 5: the PySR's final equation, its code as written, with the constants fitted on this split's training bins."""
    p = np.array([-0.0003786257760895244, -0.000458853062755128, 0.0029233650817251313, 0.3118253616945589, 0.4986166926773471, 0.5036054144905977, 0.5219927689881444, 0.5412300001996531, 12.668174305066527, 12.668174305067813, 12.668265648560034])

    # PySR retracked30_cei_x0_1 on split 5 (rows in /home/dver/Documents/chemoeqmaster/chemoeqprimitive/data_retracked30, bins weighted equal): best hall-of-fame program by val score
    # score 0.105741 (val gain 0.105994 minus penalty), train gain 0.074767 bits/bin
    # 11 parameters, 143 syntax-tree nodes (chemoeq count)
    # equation (constants fitted on train): cei = tanh(G/(((C*C*G*C*(-0.000458853062755128)*(-0.0003786257760895244)/((G + 12.668174305066527)*(G + 12.668174305067813)) + C + G/(0.4986166926773471 - G/0.5036054144905977) + (G*G + 0.5219927689881444)/0.3118253616945589 + 12.668265648560034)*0.0029233650817251313)))*0.5412300001996531


    def model(C, G, p):
        return p[7]*np.tanh(G/(p[2]*(C**3*G*p[0]*p[1]/((G + p[8])*(G + p[9])) + C + G/(-G/p[5] + p[4]) + p[10] + (G*G + p[6])/p[3])))

    return model(C, G, p)


def split_6(C, G):
    """Split 6: the PySR's final equation, its code as written, with the constants fitted on this split's training bins."""
    p = np.array([-1.344006465176915, -229.43632054357494, -26.546707064659326, 0.003149398232971386, 0.02597125216240738])

    # PySR retracked30_cei_x0_1 on split 6 (rows in /home/dver/Documents/chemoeqmaster/chemoeqprimitive/data_retracked30, bins weighted equal): best hall-of-fame program by val score
    # score 0.074089 (val gain 0.074206 minus penalty), train gain 0.097303 bits/bin
    # 5 parameters, 67 syntax-tree nodes (chemoeq count)
    # equation (constants fitted on train): cei = G*(-229.43632054357494)/(-G/0.003149398232971386 - (C - 0.02597125216240738*(-C*(G - 1.344006465176915) + C)) - 26.546707064659326)


    def model(C, G, p):
        return G*p[1]/(-C - G/p[3] + p[2] + p[4]*(-C*(G + p[0]) + C))

    return model(C, G, p)


def split_7(C, G):
    """Split 7: the PySR's final equation, its code as written, with the constants fitted on this split's training bins."""
    p = np.array([0.0068074898740356216, 0.15503774313684313, 0.6040928527072501, 3.3827073430006208e-09])

    # PySR retracked30_cei_x0_1 on split 7 (rows in /home/dver/Documents/chemoeqmaster/chemoeqprimitive/data_retracked30, bins weighted equal): best hall-of-fame program by val score
    # score 0.097653 (val gain 0.097776 minus penalty), train gain 0.078241 bits/bin
    # 4 parameters, 83 syntax-tree nodes (chemoeq count)
    # equation (constants fitted on train): cei = tanh(G/(0.6040928527072501*(G + G + (C*3.3827073430006208e-9*C*C + C + G*(G + G))*0.006807489874035622 + 0.15503774313684313)))


    def model(C, G, p):
        return np.tanh(G/(p[2]*(2*G + p[0]*(C**3*p[3] + C + G*(G + G)) + p[1])))

    return model(C, G, p)


def split_8(C, G):
    """Split 8: the PySR's final equation, its code as written, with the constants fitted on this split's training bins."""
    p = np.array([-0.0030959929979572725, 0.003739875961278001, 0.005860504802244375, 0.1145385189356759, 0.22587351108095652, 0.8531493042367089, 4.483429874888592e-05])

    # PySR retracked30_cei_x0_1 on split 8 (rows in /home/dver/Documents/chemoeqmaster/chemoeqprimitive/data_retracked30, bins weighted equal): best hall-of-fame program by val score
    # score 0.111715 (val gain 0.111905 minus penalty), train gain 0.078818 bits/bin
    # 7 parameters, 120 syntax-tree nodes (chemoeq count)
    # equation (constants fitted on train): cei = tanh(G/(G + G*0.22587351108095652/(G + G + G + G - 1*0.8531493042367089 - 0.0030959929979572725) + 0.005860504802244375*(C*4.483429874888592e-5*C + G*(G + G)) + (C + G + G)*0.003739875961278001 + 0.1145385189356759))


    def model(C, G, p):
        return np.tanh(G/(G*p[4]/(4*G + p[0] - p[5]) + G + p[1]*(C + G + G) + p[2]*(C**2*p[6] + G*(G + G)) + p[3]))

    return model(C, G, p)


def split_9(C, G):
    """Split 9: the PySR's final equation, its code as written, with the constants fitted on this split's training bins."""
    p = np.array([-0.4488939633113519, 0.00023004858985904803, 0.0034744825727312857, 0.003710772574606815, 0.04793791701192501, 0.11688290157543954])

    # PySR retracked30_cei_x0_1 on split 9 (rows in /home/dver/Documents/chemoeqmaster/chemoeqprimitive/data_retracked30, bins weighted equal): best hall-of-fame program by val score
    # score 0.080417 (val gain 0.080575 minus penalty), train gain 0.093475 bits/bin
    # 6 parameters, 98 syntax-tree nodes (chemoeq count)
    # equation (constants fitted on train): cei = G/(G + (C + (G + G + (G + G + G)/(((G + G - 0.4488939633113519)*0.04793791701192501)))*(C*0.00023004858985904803*C*0.0034744825727312857 + G + G))*0.003710772574606815 + 0.11688290157543954)


    def model(C, G, p):
        return G/(G + p[3]*(C + (2*G + (G + G + G)/(p[4]*(2*G + p[0])))*(C**2*p[1]*p[2] + 2*G)) + p[5])

    return model(C, G, p)


def split_10(C, G):
    """Split 10: the PySR's final equation, its code as written, with the constants fitted on this split's training bins."""
    p = np.array([0.008416725478082154, 0.09893717125942919, 1.954589163634489, 315.8320810313568, 80.22800986710838, 90.101154320639])

    # PySR retracked30_cei_x0_1 on split 10 (rows in /home/dver/Documents/chemoeqmaster/chemoeqprimitive/data_retracked30, bins weighted equal): best hall-of-fame program by val score
    # score 0.081763 (val gain 0.081970 minus penalty), train gain 0.085794 bits/bin
    # 6 parameters, 147 syntax-tree nodes (chemoeq count)
    # equation (constants fitted on train): cei = tanh((G + G + G)/(0.008416725478082154*(C*C/(315.8320810313568*90.101154320639) + C + G*(G + G + G) + (C + C + 80.22800986710838)/(C - (C*(G*(G + G + G) + G + G + G) + 0.09893717125942919)))))/1.954589163634489


    def model(C, G, p):
        return np.tanh((G + G + G)/(p[0]*(C**2/(p[3]*p[5]) + C + G*(G + G + G) + (2*C + p[4])/(-C*(G*(G + G + G) + G + G + G) + C - p[1]))))/p[2]

    return model(C, G, p)


def split_11(C, G):
    """Split 11: the PySR's final equation, its code as written, with the constants fitted on this split's training bins."""
    p = np.array([-0.003365973701506013, -0.13453705808017746, 0.16160601211614617, 0.5305420370966306, 0.5398934829337126, 0.5515778162292634, 1.2458186641220534, 4.556216102194918e-05])

    # PySR retracked30_cei_x0_1 on split 11 (rows in /home/dver/Documents/chemoeqmaster/chemoeqprimitive/data_retracked30, bins weighted equal): best hall-of-fame program by val score
    # score 0.085281 (val gain 0.085477 minus penalty), train gain 0.080680 bits/bin
    # 8 parameters, 116 syntax-tree nodes (chemoeq count)
    # equation (constants fitted on train): cei = G/(G - (-0.5305420370966306*(G + 0.16160601211614617) + ((C - (G + G)/((G*0.5515778162292634 - 0.13453705808017746)*(G + G - 1*1.2458186641220534)))*exp(C*4.556216102194918e-5) + (G - 1*0.5398934829337126)*(G + G))*(-0.003365973701506013)))


    def model(C, G, p):
        return G/(G - p[0]*((C - (G + G)/((2*G - p[6])*(G*p[5] + p[1])))*np.exp(C*p[7]) + (G + G)*(G - p[4])) + p[3]*(G + p[2]))

    return model(C, G, p)


def split_12(C, G):
    """Split 12: the PySR's final equation, its code as written, with the constants fitted on this split's training bins."""
    p = np.array([-0.0677370678937542, -0.23092978011928733, 0.0025167593823426193, 0.7933302013554753, 2.089459282888444, 3.094095073276778e-05, 6.751382395588669e-05])

    # PySR retracked30_cei_x0_1 on split 12 (rows in /home/dver/Documents/chemoeqmaster/chemoeqprimitive/data_retracked30, bins weighted equal): best hall-of-fame program by val score
    # score 0.095136 (val gain 0.095322 minus penalty), train gain 0.079439 bits/bin
    # 7 parameters, 116 syntax-tree nodes (chemoeq count)
    # equation (constants fitted on train): cei = tanh(G/(((G + (C + (G + 2.089459282888444)*(G + G + (C*C*6.751382395588669e-5 + G)/(G + (C - G)*3.094095073276778e-5 - 0.23092978011928733)))*0.0025167593823426193 - 1*(-0.0677370678937542))/0.7933302013554753)))


    def model(C, G, p):
        return np.tanh(G*p[3]/(G - p[0] + p[2]*(C + (G + p[4])*(2*G + (C**2*p[6] + G)/(G + p[1] + p[5]*(C - G))))))

    return model(C, G, p)


def split_13(C, G):
    """Split 13: the PySR's final equation, its code as written, with the constants fitted on this split's training bins."""
    p = np.array([-0.007680935611048187, -0.37851285303795523, -0.487383346226453, -0.642164003845218, 1.8509303950679803, 12.616007532007504, 40.08873250650324])

    # PySR retracked30_cei_x0_1 on split 13 (rows in /home/dver/Documents/chemoeqmaster/chemoeqprimitive/data_retracked30, bins weighted equal): best hall-of-fame program by val score
    # score 0.074823 (val gain 0.075001 minus penalty), train gain 0.091674 bits/bin
    # 7 parameters, 108 syntax-tree nodes (chemoeq count)
    # equation (constants fitted on train): cei = tanh(G/((-0.007680935611048187)*(-0.37851285303795523)*(C + G*(C + G*G)/40.08873250650324 + (G + G + G - 0.642164003845218)*12.616007532007504/(G + G - 0.487383346226453))))/1.8509303950679803


    def model(C, G, p):
        return np.tanh(G/(p[0]*p[1]*(C + G*(C + G*G)/p[6] + p[5]*(3*G + p[3])/(2*G + p[2]))))/p[4]

    return model(C, G, p)


def split_14(C, G):
    """Split 14: the PySR's final equation, its code as written, with the constants fitted on this split's training bins."""
    p = np.array([-0.7628684358149795, 0.4734257123572783, 0.545988695792571, 44.356509144167404, 52.560952178530144, 6.707979542084235])

    # PySR retracked30_cei_x0_1 on split 14 (rows in /home/dver/Documents/chemoeqmaster/chemoeqprimitive/data_retracked30, bins weighted equal): best hall-of-fame program by val score
    # score 0.100963 (val gain 0.101144 minus penalty), train gain 0.087166 bits/bin
    # 6 parameters, 121 syntax-tree nodes (chemoeq count)
    # equation (constants fitted on train): cei = tanh(G/(((G/(G*(G + G) + G + G + G - 0.7628684358149795) + (C + G*(C/44.356509144167404 + G) - G + G + G + G*G + G)/52.560952178530144 + 0.4734257123572783)/6.707979542084235)))*0.545988695792571


    def model(C, G, p):
        return p[2]*np.tanh(G*p[5]/(G/(G*(G + G) + 3*G + p[0]) + p[1] + (C + G*(C/p[3] + G) + G*G + 2*G)/p[4]))

    return model(C, G, p)


def split_15(C, G):
    """Split 15: the PySR's final equation, its code as written, with the constants fitted on this split's training bins."""
    p = np.array([-0.22087308468297315, 0.00010418398152079823, 0.0030716799123670225, 0.10815903630785809, 42.416979159384965])

    # PySR retracked30_cei_x0_1 on split 15 (rows in /home/dver/Documents/chemoeqmaster/chemoeqprimitive/data_retracked30, bins weighted equal): best hall-of-fame program by val score
    # score 0.085597 (val gain 0.085731 minus penalty), train gain 0.093532 bits/bin
    # 5 parameters, 84 syntax-tree nodes (chemoeq count)
    # equation (constants fitted on train): cei = G/(G + (C + G*(C*C*0.00010418398152079823 + (G + 42.416979159384965)*(G + G + G - 0.22087308468297315))/(G - 0.22087308468297315))*0.0030716799123670225 + 0.10815903630785809)


    def model(C, G, p):
        return G/(G + p[2]*(C + G*(C**2*p[1] + (G + p[4])*(3*G + p[0]))/(G + p[0])) + p[3])

    return model(C, G, p)


def split_16(C, G):
    """Split 16: the PySR's final equation, its code as written, with the constants fitted on this split's training bins."""
    p = np.array([-0.019969792642159624, -0.22720202908317727, 0.00011770283716492482, 0.002221538458631078, 0.01606074832358692, 0.05108735516391734])

    # PySR retracked30_cei_x0_1 on split 16 (rows in /home/dver/Documents/chemoeqmaster/chemoeqprimitive/data_retracked30, bins weighted equal): best hall-of-fame program by val score
    # score 0.086864 (val gain 0.087061 minus penalty), train gain 0.091590 bits/bin
    # 6 parameters, 137 syntax-tree nodes (chemoeq count)
    # equation (constants fitted on train): cei = (G + G + G + G + G)/(0.01606074832358692*(C + (G + 0.05108735516391734)/0.002221538458631078 + (C*G*(-0.019969792642159624) + C*C*0.00011770283716492482 + G*(G + G + G + G) + G + G + G + G + G + G)/tanh(G - 0.22720202908317727)))


    def model(C, G, p):
        return (G + G + G + G + G)/(p[4]*(C + (C**2*p[2] + C*G*p[0] + G*(G + G + G + G) + 6*G)/np.tanh(G + p[1]) + (G + p[5])/p[3]))

    return model(C, G, p)


def split_17(C, G):
    """Split 17: the PySR's final equation, its code as written, with the constants fitted on this split's training bins."""
    p = np.array([-0.0645159274691152, -58.85810306759361, -8.335737592009014e-05, 0.003536032380689035, 0.00470855515332586, 0.2747957260003737])

    # PySR retracked30_cei_x0_1 on split 17 (rows in /home/dver/Documents/chemoeqmaster/chemoeqprimitive/data_retracked30, bins weighted equal): best hall-of-fame program by val score
    # score 0.097327 (val gain 0.097477 minus penalty), train gain 0.081717 bits/bin
    # 6 parameters, 90 syntax-tree nodes (chemoeq count)
    # equation (constants fitted on train): cei = G/(G + (-(-C + C*C*(-8.335737592009014e-5)) + (-G - 58.85810306759361)*(-(G + G + 0.2747957260003737) + 0.00470855515332586/(G*G - 0.0645159274691152)))*0.003536032380689035)


    def model(C, G, p):
        return G/(G + p[3]*(-C**2*p[2] + C + (-G + p[1])*(-2*G + p[4]/(G*G + p[0]) - p[5])))

    return model(C, G, p)


def split_18(C, G):
    """Split 18: the PySR's final equation, its code as written, with the constants fitted on this split's training bins."""
    p = np.array([-0.0015732483008264533, 0.06494718467060641, 2.9079816895218594e-09, 236.92379002066517, 266.9665851690245])

    # PySR retracked30_cei_x0_1 on split 18 (rows in /home/dver/Documents/chemoeqmaster/chemoeqprimitive/data_retracked30, bins weighted equal): best hall-of-fame program by val score
    # score 0.065239 (val gain 0.065381 minus penalty), train gain 0.095579 bits/bin
    # 5 parameters, 92 syntax-tree nodes (chemoeq count)
    # equation (constants fitted on train): cei = tanh(G*236.92379002066517/(C*2.9079816895218594e-9*C*C + C + G + G + (G + 0.06494718467060641)*(G + G + G + 266.9665851690245))) - 0.0015732483008264533 - 0.0015732483008264533


    def model(C, G, p):
        return 2*p[0] + np.tanh(G*p[3]/(C**3*p[2] + C + 2*G + (G + p[1])*(3*G + p[4])))

    return model(C, G, p)


def split_19(C, G):
    """Split 19: the PySR's final equation, its code as written, with the constants fitted on this split's training bins."""
    p = np.array([-0.051299645232444506, 0.0018338141246503363, 0.003913281682831774, 0.004552132759208315, 0.015253811605668716, 0.017216351250428568, 0.03449088843716822, 0.06224413610365096, 0.6578639452580354])

    # PySR retracked30_cei_x0_1 on split 19 (rows in /home/dver/Documents/chemoeqmaster/chemoeqprimitive/data_retracked30, bins weighted equal): best hall-of-fame program by val score
    # score 0.107669 (val gain 0.107908 minus penalty), train gain 0.074699 bits/bin
    # 9 parameters, 149 syntax-tree nodes (chemoeq count)
    # equation (constants fitted on train): cei = G*0.6578639452580354/(G + (C - (-(G + G)*(G + G) - (G - ((C*G - 0.015253811605668716*C*(C + 0.003913281682831774))*G*0.017216351250428568 - G))/(G*G - 0.051299645232444506) + (C*G - 0.004552132759208315*C*C)*0.03449088843716822))*0.0018338141246503363 + 0.06224413610365096)


    def model(C, G, p):
        return G*p[8]/(G + p[1]*(C - p[6]*(-C**2*p[3] + C*G) + (G + G)*(G + G) + (-G*p[5]*(C*G - C*p[4]*(C + p[2])) + 2*G)/(G*G + p[0])) + p[7])

    return model(C, G, p)


def split_20(C, G):
    """Split 20: the PySR's final equation, its code as written, with the constants fitted on this split's training bins."""
    p = np.array([0.011164435835088457, 11.690414194604715, 11.726565748824624, 11.745934918914887, 12.166348312483711, 16.9458999065054, 16.966460898208357, 17.043262192822837, 8.338975335179985, 8.462502853823073])

    # PySR retracked30_cei_x0_1 on split 20 (rows in /home/dver/Documents/chemoeqmaster/chemoeqprimitive/data_retracked30, bins weighted equal): best hall-of-fame program by val score
    # score 0.071433 (val gain 0.071671 minus penalty), train gain 0.097036 bits/bin
    # 10 parameters, 138 syntax-tree nodes (chemoeq count)
    # equation (constants fitted on train): cei = tanh((G + G)/(G + G - G/(12.166348312483711 - C) + (C + (G + (C/11.745934918914887 + 16.9458999065054)/8.338975335179985)*(C/(11.726565748824624*16.966460898208357) + G + 11.690414194604715))/(17.043262192822837*8.462502853823073))) - 1*0.011164435835088457


    def model(C, G, p):
        return -p[0] + np.tanh((G + G)/(2*G - G/(-C + p[4]) + (C + (G + (C/p[3] + p[5])/p[8])*(C/(p[2]*p[6]) + G + p[1]))/(p[7]*p[9])))

    return model(C, G, p)


def split_21(C, G):
    """Split 21: the PySR's final equation, its code as written, with the constants fitted on this split's training bins."""
    p = np.array([-0.0025565786822696677, -0.004186380604539133, 0.05132300174174041, 0.10442115812073903])

    # PySR retracked30_cei_x0_1 on split 21 (rows in /home/dver/Documents/chemoeqmaster/chemoeqprimitive/data_retracked30, bins weighted equal): best hall-of-fame program by val score
    # score 0.085842 (val gain 0.085959 minus penalty), train gain 0.079268 bits/bin
    # 4 parameters, 77 syntax-tree nodes (chemoeq count)
    # equation (constants fitted on train): cei = tanh(G/(-(-0.004186380604539133)*C + G + (-(-0.0025565786822696677)*C*G + G)*0.05132300174174041 + 0.10442115812073903))


    def model(C, G, p):
        return np.tanh(G/(-C*p[1] + G + p[2]*(-C*G*p[0] + G) + p[3]))

    return model(C, G, p)


def split_22(C, G):
    """Split 22: the PySR's final equation, its code as written, with the constants fitted on this split's training bins."""
    p = np.array([-0.031209575596697105, 0.00012212622469673685, 0.003828596707722889, 0.036285122704091746, 0.08066653720544371])

    # PySR retracked30_cei_x0_1 on split 22 (rows in /home/dver/Documents/chemoeqmaster/chemoeqprimitive/data_retracked30, bins weighted equal): best hall-of-fame program by val score
    # score 0.099262 (val gain 0.099410 minus penalty), train gain 0.087970 bits/bin
    # 5 parameters, 98 syntax-tree nodes (chemoeq count)
    # equation (constants fitted on train): cei = tanh(G/(G + (C*C*0.00012212622469673685 + C + G*(C*(-0.031209575596697105) + G + G + G + G) + (G + G)/0.036285122704091746)*0.003828596707722889 + 0.08066653720544371))


    def model(C, G, p):
        return np.tanh(G/(G + p[2]*(C**2*p[1] + C + G*(C*p[0] + 4*G) + (G + G)/p[3]) + p[4]))

    return model(C, G, p)


def split_23(C, G):
    """Split 23: the PySR's final equation, its code as written, with the constants fitted on this split's training bins."""
    p = np.array([0.0021697857082056712, 1.3325743481887762, 1.9659122083398481, 2.0100747282793213e-09, 20.785296739889066])

    # PySR retracked30_cei_x0_1 on split 23 (rows in /home/dver/Documents/chemoeqmaster/chemoeqprimitive/data_retracked30, bins weighted equal): best hall-of-fame program by val score
    # score 0.093568 (val gain 0.093702 minus penalty), train gain 0.086662 bits/bin
    # 5 parameters, 84 syntax-tree nodes (chemoeq count)
    # equation (constants fitted on train): cei = tanh(G/((((C + G*G + 20.785296739889066)*0.0021697857082056712))*(C*(C + C)*2.0100747282793213e-9 + 1.3325743481887762)))/1.9659122083398481


    def model(C, G, p):
        return np.tanh(G/(p[0]*(C*p[3]*(C + C) + p[1])*(C + G*G + p[4])))/p[2]

    return model(C, G, p)


def split_24(C, G):
    """Split 24: the PySR's final equation, its code as written, with the constants fitted on this split's training bins."""
    p = np.array([-0.010897932265071058, 0.0322510016265241, 0.045916266818900826, 0.048799594609829064, 0.10978189960566395, 11.920461868554357, 12.569367412029452, 25.13850018831614, 25.138624207853013])

    # PySR retracked30_cei_x0_1 on split 24 (rows in /home/dver/Documents/chemoeqmaster/chemoeqprimitive/data_retracked30, bins weighted equal): best hall-of-fame program by val score
    # score 0.078474 (val gain 0.078697 minus penalty), train gain 0.086753 bits/bin
    # 9 parameters, 133 syntax-tree nodes (chemoeq count)
    # equation (constants fitted on train): cei = tanh(G*(11.920461868554357/(C + G + (G + G)*(-0.0322510016265241*G/0.045916266818900826 + G + 11.920461868554357) + 25.13850018831614) - 0.010897932265071058/(G + 12.569367412029452))/(G/(((C + 25.138624207853013)*0.10978189960566395)) + 0.048799594609829064))


    def model(C, G, p):
        return np.tanh(G*(p[0]/(G + p[6]) + p[5]/(C + G + p[7] + (G + G)*(-G*p[1]/p[2] + G + p[5])))/(G/(p[4]*(C + p[8])) + p[3]))

    return model(C, G, p)


def split_25(C, G):
    """Split 25: the PySR's final equation, its code as written, with the constants fitted on this split's training bins."""
    p = np.array([1.8486284136264608, 18.326022271627014, 18.326022271628396, 19.442668234045712, 7.454511588323367e-05])

    # PySR retracked30_cei_x0_1 on split 25 (rows in /home/dver/Documents/chemoeqmaster/chemoeqprimitive/data_retracked30, bins weighted equal): best hall-of-fame program by val score
    # score 0.090991 (val gain 0.091109 minus penalty), train gain 0.071811 bits/bin
    # 5 parameters, 68 syntax-tree nodes (chemoeq count)
    # equation (constants fitted on train): cei = tanh(G*18.326022271627014/((C + 19.442668234045712)/18.326022271628396))/(C*7.454511588323367e-5 + 1.8486284136264608)


    def model(C, G, p):
        return np.tanh(G*p[1]*p[2]/(C + p[3]))/(C*p[4] + p[0])

    return model(C, G, p)


def split_26(C, G):
    """Split 26: the PySR's final equation, its code as written, with the constants fitted on this split's training bins."""
    p = np.array([-0.13313918538953692, 0.00012299053001806992, 0.0006571854338702853, 0.0020255187251187923, 0.10893856039813853, 0.6228215882690635, 0.6804382867106026, 1.409402688675762, 1.4306045554037963, 1.4461918999356975])

    # PySR retracked30_cei_x0_1 on split 26 (rows in /home/dver/Documents/chemoeqmaster/chemoeqprimitive/data_retracked30, bins weighted equal): best hall-of-fame program by val score
    # score 0.078437 (val gain 0.078677 minus penalty), train gain 0.093315 bits/bin
    # 10 parameters, 140 syntax-tree nodes (chemoeq count)
    # equation (constants fitted on train): cei = (C - (C - G))/(G/0.6228215882690635 + (C*C*0.00012299053001806992 + C + C*C*0.0006571854338702853/(G - 1*1.409402688675762 + 1.4461918999356975) + G*(G + G) + (G + 1.4306045554037963)/(G*(G - 1*0.6804382867106026) + G - 0.13313918538953692))*0.0020255187251187923 + 0.10893856039813853)


    def model(C, G, p):
        return (C - (C - G))/(G/p[5] + p[3]*(C**2*p[1] + C**2*p[2]/(G - p[7] + p[9]) + C + G*(G + G) + (G + p[8])/(G*(G - p[6]) + G + p[0])) + p[4])

    return model(C, G, p)


def split_27(C, G):
    """Split 27: the PySR's final equation, its code as written, with the constants fitted on this split's training bins."""
    p = np.array([0.0038221568202979825, 0.0049001021516603144, 0.10034309830383419, 0.2651923167104901, 0.27821685806742835, 0.42144915435470054, 2.2293437036476105e-13])

    # PySR retracked30_cei_x0_1 on split 27 (rows in /home/dver/Documents/chemoeqmaster/chemoeqprimitive/data_retracked30, bins weighted equal): best hall-of-fame program by val score
    # score 0.099023 (val gain 0.099237 minus penalty), train gain 0.083999 bits/bin
    # 7 parameters, 144 syntax-tree nodes (chemoeq count)
    # equation (constants fitted on train): cei = C*G/(((C*(C*C*C*C*2.2293437036476105e-13 + C + G*G + (G + G)/0.0049001021516603144 + (G + G + G*G*G/(0.10034309830383419 - G*G))/(0.27821685806742835*(0.10034309830383419 - G*G))) + 0.42144915435470054/(G*0.2651923167104901 - 1*2.2293437036476105e-13))*0.0038221568202979825))


    def model(C, G, p):
        return C*G/(p[0]*(C*(C**4*p[6] + C + G*G + (G**3/(-G*G + p[2]) + 2*G)/(p[4]*(-G*G + p[2])) + (G + G)/p[1]) + p[5]/(G*p[3] - p[6])))

    return model(C, G, p)


def split_28(C, G):
    """Split 28: the PySR's final equation, its code as written, with the constants fitted on this split's training bins."""
    p = np.array([0.0042766327187797205, 0.1396487782646997, 3.793321339197513e-09])

    # PySR retracked30_cei_x0_1 on split 28 (rows in /home/dver/Documents/chemoeqmaster/chemoeqprimitive/data_retracked30, bins weighted equal): best hall-of-fame program by val score
    # score 0.083748 (val gain 0.083862 minus penalty), train gain 0.083344 bits/bin
    # 3 parameters, 84 syntax-tree nodes (chemoeq count)
    # equation (constants fitted on train): cei = tanh(G/(G + (C*3.793321339197513e-9*C*C + C + G*(G + G + G) + G + G)*0.0042766327187797205 + 0.1396487782646997))


    def model(C, G, p):
        return np.tanh(G/(G + p[0]*(C**3*p[2] + C + G*(G + G + G) + 2*G) + p[1]))

    return model(C, G, p)


def split_29(C, G):
    """Split 29: the PySR's final equation, its code as written, with the constants fitted on this split's training bins."""
    p = np.array([-0.01328438621381274, -0.31170930042904504, -0.3228515936180409, -4.255209590666029, 0.010426833034192722, 0.010426833034193205, 0.01042683303419576, 0.01114229318899573, 3.1679145321037376, 4.371886052313284e-09])

    # PySR retracked30_cei_x0_1 on split 29 (rows in /home/dver/Documents/chemoeqmaster/chemoeqprimitive/data_retracked30, bins weighted equal): best hall-of-fame program by val score
    # score 0.123527 (val gain 0.123752 minus penalty), train gain 0.074836 bits/bin
    # 10 parameters, 125 syntax-tree nodes (chemoeq count)
    # equation (constants fitted on train): cei = G*3.1679145321037376/(-(-4.255209590666029)*G + (C*C*C*4.371886052313284e-9 + C + G*(G + G + G/(0.010426833034193205*(G*(G + G + 0.01114229318899573) + G - 0.3228515936180409 + 0.010426833034192722))))*0.01042683303419576 - 1*(-0.31170930042904504)) - 0.01328438621381274


    def model(C, G, p):
        return G*p[8]/(-G*p[3] - p[1] + p[6]*(C**3*p[9] + C + G*(2*G + G/(p[5]*(G*(2*G + p[7]) + G + p[2] + p[4]))))) + p[0]

    return model(C, G, p)


MODELS = {0: split_0, 1: split_1, 2: split_2, 3: split_3, 4: split_4, 5: split_5, 6: split_6, 7: split_7, 8: split_8, 9: split_9, 10: split_10, 11: split_11, 12: split_12, 13: split_13, 14: split_14, 15: split_15, 16: split_16, 17: split_17, 18: split_18, 19: split_19, 20: split_20, 21: split_21, 22: split_22, 23: split_23, 24: split_24, 25: split_25, 26: split_26, 27: split_27, 28: split_28, 29: split_29}


def clip(cei):
    """As the search scored it."""
    return np.clip(cei, -0.995, 0.995)
```
