## Supplemental file 1 for "Understanding chemotaxis through AI-guided equation discovery from quantitative experimental data": S15_pysr_cei_complexity_penalty_x10.py

```
"""S15 Table as Python: PySR equations for CEI, complexity penalty ×10.

split_<r>(C, G) gives the predicted CEI of split r (30 splits: 0-29); C is the concentration in nM, G the
gradient in nM/um, both NumPy arrays (or numbers). Each function holds the program exactly as it was written,
called with its fitted constants p.
The search scored every prediction clipped to [-0.995, 0.995]; clip() below does the same.
"""
import math

import numpy as np


def split_0(C, G):
    """Split 0: the PySR's final equation, its code as written, with the constants fitted on this split's training bins."""
    p = np.array([-0.05381223485692443, 0.005738360792066451])

    # PySR retracked30_cei_x10 on split 0 (rows in /home/dver/Documents/chemoeqmaster/chemoeqprimitive/data_retracked30, bins weighted equal): best hall-of-fame program by val score
    # score 0.082760 (val gain 0.090660 minus penalty), train gain 0.078934 bits/bin
    # 2 parameters, 59 syntax-tree nodes (chemoeq count)
    # equation (constants fitted on train): cei = tanh(G/(G + (C + G*(G + G))*0.005738360792066451 - 1*(-0.05381223485692443)))


    def model(C, G, p):
        return np.tanh(G/(G - p[0] + p[1]*(C + G*(G + G))))

    return model(C, G, p)


def split_1(C, G):
    """Split 1: the PySR's final equation, its code as written, with the constants fitted on this split's training bins."""
    p = np.array([-19.243601104689592, 0.002319870839746659, 0.0035116185733966476, 8.097908346994347e-05])

    # PySR retracked30_cei_x10 on split 1 (rows in /home/dver/Documents/chemoeqmaster/chemoeqprimitive/data_retracked30, bins weighted equal): best hall-of-fame program by val score
    # score 0.067988 (val gain 0.077888 minus penalty), train gain 0.093273 bits/bin
    # 4 parameters, 59 syntax-tree nodes (chemoeq count)
    # equation (constants fitted on train): cei = G/(0.0035116185733966476*(C*C*8.097908346994347e-5 + C + G*G + G/0.002319870839746659 - 1*(-19.243601104689592)))


    def model(C, G, p):
        return G/(p[2]*(C**2*p[3] + C + G*G + G/p[1] - p[0]))

    return model(C, G, p)


def split_2(C, G):
    """Split 2: the PySR's final equation, its code as written, with the constants fitted on this split's training bins."""
    p = np.array([-0.10725712232717927, -212.22062691255724, -72.79341544939925, -76.33811578649467])

    # PySR retracked30_cei_x10 on split 2 (rows in /home/dver/Documents/chemoeqmaster/chemoeqprimitive/data_retracked30, bins weighted equal): best hall-of-fame program by val score
    # score 0.060029 (val gain 0.069429 minus penalty), train gain 0.086749 bits/bin
    # 4 parameters, 54 syntax-tree nodes (chemoeq count)
    # equation (constants fitted on train): cei = G/(G + (-C + G*(C/(-72.79341544939925) - 76.33811578649467))/(-212.22062691255724) - 1*(-0.10725712232717927))


    def model(C, G, p):
        return G/(G - p[0] + (-C + G*(C/p[2] + p[3]))/p[1])

    return model(C, G, p)


def split_3(C, G):
    """Split 3: the PySR's final equation, its code as written, with the constants fitted on this split's training bins."""
    p = np.array([0.006579625120507768, 17.06285491328975])

    # PySR retracked30_cei_x10 on split 3 (rows in /home/dver/Documents/chemoeqmaster/chemoeqprimitive/data_retracked30, bins weighted equal): best hall-of-fame program by val score
    # score 0.064169 (val gain 0.070369 minus penalty), train gain 0.075406 bits/bin
    # 2 parameters, 42 syntax-tree nodes (chemoeq count)
    # equation (constants fitted on train): cei = G/(G + (C + G*(G + G) + 17.06285491328975)*0.006579625120507768)


    def model(C, G, p):
        return G/(G + p[0]*(C + G*(G + G) + p[1]))

    return model(C, G, p)


def split_4(C, G):
    """Split 4: the PySR's final equation, its code as written, with the constants fitted on this split's training bins."""
    p = np.array([15.112272633693758, 194.55212825002366, 265.7048508747298])

    # PySR retracked30_cei_x10 on split 4 (rows in /home/dver/Documents/chemoeqmaster/chemoeqprimitive/data_retracked30, bins weighted equal): best hall-of-fame program by val score
    # score 0.089513 (val gain 0.096913 minus penalty), train gain 0.083002 bits/bin
    # 3 parameters, 44 syntax-tree nodes (chemoeq count)
    # equation (constants fitted on train): cei = G*194.55212825002366/(C + G*(G + G + 265.7048508747298) + 15.112272633693758)


    def model(C, G, p):
        return G*p[1]/(C + G*(2*G + p[2]) + p[0])

    return model(C, G, p)


def split_5(C, G):
    """Split 5: the PySR's final equation, its code as written, with the constants fitted on this split's training bins."""
    p = np.array([0.005948379525815416, 0.1522327963897265])

    # PySR retracked30_cei_x10 on split 5 (rows in /home/dver/Documents/chemoeqmaster/chemoeqprimitive/data_retracked30, bins weighted equal): best hall-of-fame program by val score
    # score 0.093484 (val gain 0.100084 minus penalty), train gain 0.068065 bits/bin
    # 2 parameters, 46 syntax-tree nodes (chemoeq count)
    # equation (constants fitted on train): cei = G/(G + (C + (G + G)*(G + G))*0.005948379525815416 + 0.1522327963897265)


    def model(C, G, p):
        return G/(G + p[0]*(C + (G + G)*(G + G)) + p[1])

    return model(C, G, p)


def split_6(C, G):
    """Split 6: the PySR's final equation, its code as written, with the constants fitted on this split's training bins."""
    p = np.array([-0.53301879977588, -16.01458542655939, 311.6767674346262])

    # PySR retracked30_cei_x10 on split 6 (rows in /home/dver/Documents/chemoeqmaster/chemoeqprimitive/data_retracked30, bins weighted equal): best hall-of-fame program by val score
    # score 0.063743 (val gain 0.073343 minus penalty), train gain 0.096668 bits/bin
    # 3 parameters, 66 syntax-tree nodes (chemoeq count)
    # equation (constants fitted on train): cei = tanh(311.6767674346262*G/(-(C + (G + G)*(G + G)) - 16.01458542655939))*(-0.53301879977588)


    def model(C, G, p):
        return p[0]*np.tanh(G*p[2]/(p[1] - (C + (G + G)*(G + G))))

    return model(C, G, p)


def split_7(C, G):
    """Split 7: the PySR's final equation, its code as written, with the constants fitted on this split's training bins."""
    p = np.array([-0.0028808802439014474, -0.004007472407953611, -0.03609736538033725, -4.344610278246943, -5.357627559773653])

    # PySR retracked30_cei_x10 on split 7 (rows in /home/dver/Documents/chemoeqmaster/chemoeqprimitive/data_retracked30, bins weighted equal): best hall-of-fame program by val score
    # score 0.083681 (val gain 0.095781 minus penalty), train gain 0.076807 bits/bin
    # 5 parameters, 71 syntax-tree nodes (chemoeq count)
    # equation (constants fitted on train): cei = C*(G/(-0.004007472407953611) + G)/(((C - 1*(-4.344610278246943))*(-(-(-0.03609736538033725)*C*G + C - G/(-0.0028808802439014474)) - 5.357627559773653)))


    def model(C, G, p):
        return C*(G + G/p[1])/((C - p[3])*(C*G*p[2] - C + G/p[0] + p[4]))

    return model(C, G, p)


def split_8(C, G):
    """Split 8: the PySR's final equation, its code as written, with the constants fitted on this split's training bins."""
    p = np.array([0.00016388682914783006, 0.0041753339970576515, 0.14868959498916498])

    # PySR retracked30_cei_x10 on split 8 (rows in /home/dver/Documents/chemoeqmaster/chemoeqprimitive/data_retracked30, bins weighted equal): best hall-of-fame program by val score
    # score 0.099413 (val gain 0.108213 minus penalty), train gain 0.075960 bits/bin
    # 3 parameters, 58 syntax-tree nodes (chemoeq count)
    # equation (constants fitted on train): cei = tanh(G/(C*(G*0.00016388682914783006 + 0.0041753339970576515) + G + 0.14868959498916498))


    def model(C, G, p):
        return np.tanh(G/(C*(G*p[0] + p[1]) + G + p[2]))

    return model(C, G, p)


def split_9(C, G):
    """Split 9: the PySR's final equation, its code as written, with the constants fitted on this split's training bins."""
    p = np.array([302.74525328329804, 31.714799057406854, 440.42354502530293, 7.375256850573933e-05])

    # PySR retracked30_cei_x10 on split 9 (rows in /home/dver/Documents/chemoeqmaster/chemoeqprimitive/data_retracked30, bins weighted equal): best hall-of-fame program by val score
    # score 0.070773 (val gain 0.079873 minus penalty), train gain 0.091468 bits/bin
    # 4 parameters, 51 syntax-tree nodes (chemoeq count)
    # equation (constants fitted on train): cei = G*302.74525328329804/(C*C*7.375256850573933e-5 + C + 440.4235450253029*G + 31.714799057406854)


    def model(C, G, p):
        return G*p[0]/(C**2*p[3] + C + G*p[2] + p[1])

    return model(C, G, p)


def split_10(C, G):
    """Split 10: the PySR's final equation, its code as written, with the constants fitted on this split's training bins."""
    p = np.array([0.0025064223955619898, 0.024307953956577137, 0.4683655743603413, 14.200239127594475])

    # PySR retracked30_cei_x10 on split 10 (rows in /home/dver/Documents/chemoeqmaster/chemoeqprimitive/data_retracked30, bins weighted equal): best hall-of-fame program by val score
    # score 0.069135 (val gain 0.079635 minus penalty), train gain 0.083325 bits/bin
    # 4 parameters, 65 syntax-tree nodes (chemoeq count)
    # equation (constants fitted on train): cei = tanh(G/(0.0025064223955619898*(G*C*0.024307953956577137 + C + 14.200239127594475)))*0.4683655743603413


    def model(C, G, p):
        return p[2]*np.tanh(G/(p[0]*(C*G*p[1] + C + p[3])))

    return model(C, G, p)


def split_11(C, G):
    """Split 11: the PySR's final equation, its code as written, with the constants fitted on this split's training bins."""
    p = np.array([-0.002563815663645416, -0.031418405199253485, 0.06837115227291184, 0.6582566919868137])

    # PySR retracked30_cei_x10 on split 11 (rows in /home/dver/Documents/chemoeqmaster/chemoeqprimitive/data_retracked30, bins weighted equal): best hall-of-fame program by val score
    # score 0.073688 (val gain 0.082888 minus penalty), train gain 0.078022 bits/bin
    # 4 parameters, 52 syntax-tree nodes (chemoeq count)
    # equation (constants fitted on train): cei = 0.6582566919868137*G/(G + (G*C*(-0.031418405199253485) - C)*(-0.002563815663645416) + 0.06837115227291184)


    def model(C, G, p):
        return G*p[3]/(G + p[0]*(C*G*p[1] - C) + p[2])

    return model(C, G, p)


def split_12(C, G):
    """Split 12: the PySR's final equation, its code as written, with the constants fitted on this split's training bins."""
    p = np.array([-0.056567606404787266, -1.7150733222900357e-11, 0.0031278295865278007])

    # PySR retracked30_cei_x10 on split 12 (rows in /home/dver/Documents/chemoeqmaster/chemoeqprimitive/data_retracked30, bins weighted equal): best hall-of-fame program by val score
    # score 0.084037 (val gain 0.091937 minus penalty), train gain 0.076913 bits/bin
    # 3 parameters, 49 syntax-tree nodes (chemoeq count)
    # equation (constants fitted on train): cei = G/(G - (-(C*0.0031278295865278007 - (C*C*C*(-1.7150733222900357e-11) - G)) - 0.056567606404787266))


    def model(C, G, p):
        return G/(-C**3*p[1] + C*p[2] + 2*G - p[0])

    return model(C, G, p)


def split_13(C, G):
    """Split 13: the PySR's final equation, its code as written, with the constants fitted on this split's training bins."""
    p = np.array([-0.002176737497765423, 0.05187124249316287, 0.6369530784349214, 4.5592586060497746e-05])

    # PySR retracked30_cei_x10 on split 13 (rows in /home/dver/Documents/chemoeqmaster/chemoeqprimitive/data_retracked30, bins weighted equal): best hall-of-fame program by val score
    # score 0.064709 (val gain 0.074309 minus penalty), train gain 0.090372 bits/bin
    # 4 parameters, 56 syntax-tree nodes (chemoeq count)
    # equation (constants fitted on train): cei = G*0.6369530784349214/(G - (-0.002176737497765423)*((C + C)*C*4.5592586060497746e-5 + C) + 0.05187124249316287)


    def model(C, G, p):
        return G*p[2]/(G - p[0]*(C*p[3]*(C + C) + C) + p[1])

    return model(C, G, p)


def split_14(C, G):
    """Split 14: the PySR's final equation, its code as written, with the constants fitted on this split's training bins."""
    p = np.array([214.69839006869242, 22.617503326511493, 313.047731910909])

    # PySR retracked30_cei_x10 on split 14 (rows in /home/dver/Documents/chemoeqmaster/chemoeqprimitive/data_retracked30, bins weighted equal): best hall-of-fame program by val score
    # score 0.090998 (val gain 0.098398 minus penalty), train gain 0.082842 bits/bin
    # 3 parameters, 44 syntax-tree nodes (chemoeq count)
    # equation (constants fitted on train): cei = G/(((C + G*(G + G + G + 313.047731910909) + 22.617503326511493)/214.69839006869242))


    def model(C, G, p):
        return G*p[0]/(C + G*(3*G + p[2]) + p[1])

    return model(C, G, p)


def split_15(C, G):
    """Split 15: the PySR's final equation, its code as written, with the constants fitted on this split's training bins."""
    p = np.array([-209.10054893271493, -277.68813872634803, 21.263565772253678])

    # PySR retracked30_cei_x10 on split 15 (rows in /home/dver/Documents/chemoeqmaster/chemoeqprimitive/data_retracked30, bins weighted equal): best hall-of-fame program by val score
    # score 0.073827 (val gain 0.081627 minus penalty), train gain 0.088900 bits/bin
    # 3 parameters, 48 syntax-tree nodes (chemoeq count)
    # equation (constants fitted on train): cei = G*(-209.10054893271493)/(-C + G*(-G - G - G - 277.68813872634803) - 1*21.263565772253678)


    def model(C, G, p):
        return G*p[0]/(-C + G*(-3*G + p[1]) - p[2])

    return model(C, G, p)


def split_16(C, G):
    """Split 16: the PySR's final equation, its code as written, with the constants fitted on this split's training bins."""
    p = np.array([0.0039097100125858745, 0.005177035462214582, 11.125454093703157])

    # PySR retracked30_cei_x10 on split 16 (rows in /home/dver/Documents/chemoeqmaster/chemoeqprimitive/data_retracked30, bins weighted equal): best hall-of-fame program by val score
    # score 0.073108 (val gain 0.081008 minus penalty), train gain 0.086556 bits/bin
    # 3 parameters, 49 syntax-tree nodes (chemoeq count)
    # equation (constants fitted on train): cei = G/(0.005177035462214582*(C + G*(G + G) + G/0.0039097100125858745 + 11.125454093703157))


    def model(C, G, p):
        return G/(p[1]*(C + G*(G + G) + G/p[0] + p[2]))

    return model(C, G, p)


def split_17(C, G):
    """Split 17: the PySR's final equation, its code as written, with the constants fitted on this split's training bins."""
    p = np.array([0.004341868368219001, 0.03185767428375425, 0.16249899409461158])

    # PySR retracked30_cei_x10 on split 17 (rows in /home/dver/Documents/chemoeqmaster/chemoeqprimitive/data_retracked30, bins weighted equal): best hall-of-fame program by val score
    # score 0.086243 (val gain 0.095443 minus penalty), train gain 0.078665 bits/bin
    # 3 parameters, 62 syntax-tree nodes (chemoeq count)
    # equation (constants fitted on train): cei = tanh(G/(G + (G*C*0.03185767428375425 + C)*0.004341868368219001 + 0.16249899409461158))


    def model(C, G, p):
        return np.tanh(G/(G + p[0]*(C*G*p[1] + C) + p[2]))

    return model(C, G, p)


def split_18(C, G):
    """Split 18: the PySR's final equation, its code as written, with the constants fitted on this split's training bins."""
    p = np.array([-190.85341610032214, -9.863327213458287, 0.003982330175583837])

    # PySR retracked30_cei_x10 on split 18 (rows in /home/dver/Documents/chemoeqmaster/chemoeqprimitive/data_retracked30, bins weighted equal): best hall-of-fame program by val score
    # score 0.052988 (val gain 0.061088 minus penalty), train gain 0.091984 bits/bin
    # 3 parameters, 51 syntax-tree nodes (chemoeq count)
    # equation (constants fitted on train): cei = G*(-190.85341610032214)/(-G*(G + G) - (C + G/0.003982330175583837) - 9.863327213458287)


    def model(C, G, p):
        return G*p[0]/(-C - G*(G + G) - G/p[2] + p[1])

    return model(C, G, p)


def split_19(C, G):
    """Split 19: the PySR's final equation, its code as written, with the constants fitted on this split's training bins."""
    p = np.array([0.001320715887815171, 0.05186563156437047, 1.4304711202636016, 19.280590437983953, 6.484170742596056])

    # PySR retracked30_cei_x10 on split 19 (rows in /home/dver/Documents/chemoeqmaster/chemoeqprimitive/data_retracked30, bins weighted equal): best hall-of-fame program by val score
    # score 0.090474 (val gain 0.102774 minus penalty), train gain 0.072607 bits/bin
    # 5 parameters, 73 syntax-tree nodes (chemoeq count)
    # equation (constants fitted on train): cei = tanh(19.280590437983953*G/(0.051865631564370471*C + 1.4304711202636016))/log(0.0013207158878151711*C + 6.484170742596056)


    def model(C, G, p):
        return np.tanh(G*p[3]/(C*p[1] + p[2]))/np.log(C*p[0] + p[4])

    return model(C, G, p)


def split_20(C, G):
    """Split 20: the PySR's final equation, its code as written, with the constants fitted on this split's training bins."""
    p = np.array([-196.30934281153196, -238.2965427780588, 19.967323401728336])

    # PySR retracked30_cei_x10 on split 20 (rows in /home/dver/Documents/chemoeqmaster/chemoeqprimitive/data_retracked30, bins weighted equal): best hall-of-fame program by val score
    # score 0.062436 (val gain 0.070236 minus penalty), train gain 0.092815 bits/bin
    # 3 parameters, 48 syntax-tree nodes (chemoeq count)
    # equation (constants fitted on train): cei = G*(-196.30934281153196)/(-C + G*(-G - G - G - 238.2965427780588) - 1*19.967323401728336)


    def model(C, G, p):
        return G*p[0]/(-C + G*(-3*G + p[1]) - p[2])

    return model(C, G, p)


def split_21(C, G):
    """Split 21: the PySR's final equation, its code as written, with the constants fitted on this split's training bins."""
    p = np.array([125.8671607218637, 19.210900255272602, 203.6661462299656])

    # PySR retracked30_cei_x10 on split 21 (rows in /home/dver/Documents/chemoeqmaster/chemoeqprimitive/data_retracked30, bins weighted equal): best hall-of-fame program by val score
    # score 0.077245 (val gain 0.085045 minus penalty), train gain 0.077350 bits/bin
    # 3 parameters, 48 syntax-tree nodes (chemoeq count)
    # equation (constants fitted on train): cei = G*203.6661462299656/(C + (G + G)*(G + G + 125.8671607218637) + 19.210900255272602)


    def model(C, G, p):
        return G*p[2]/(C + p[1] + (G + G)*(2*G + p[0]))

    return model(C, G, p)


def split_22(C, G):
    """Split 22: the PySR's final equation, its code as written, with the constants fitted on this split's training bins."""
    p = np.array([0.005153690533293216, 0.06557664037024272])

    # PySR retracked30_cei_x10 on split 22 (rows in /home/dver/Documents/chemoeqmaster/chemoeqprimitive/data_retracked30, bins weighted equal): best hall-of-fame program by val score
    # score 0.087049 (val gain 0.095349 minus penalty), train gain 0.085200 bits/bin
    # 2 parameters, 63 syntax-tree nodes (chemoeq count)
    # equation (constants fitted on train): cei = tanh(G/(G + (C + (G + G)*(G + G))*0.005153690533293216 + 0.06557664037024272))


    def model(C, G, p):
        return np.tanh(G/(G + p[0]*(C + (G + G)*(G + G)) + p[1]))

    return model(C, G, p)


def split_23(C, G):
    """Split 23: the PySR's final equation, its code as written, with the constants fitted on this split's training bins."""
    p = np.array([-1.8872799091759735, -17.141234276513035, -296.10287279957913])

    # PySR retracked30_cei_x10 on split 23 (rows in /home/dver/Documents/chemoeqmaster/chemoeqprimitive/data_retracked30, bins weighted equal): best hall-of-fame program by val score
    # score 0.083774 (val gain 0.093374 minus penalty), train gain 0.083771 bits/bin
    # 3 parameters, 66 syntax-tree nodes (chemoeq count)
    # equation (constants fitted on train): cei = tanh(G*(-296.1028727995791)/(C - (-(G + G)*(G + G) - 17.141234276513035)))/(-1.8872799091759735)


    def model(C, G, p):
        return np.tanh(G*p[2]/(C - p[1] + (G + G)*(G + G)))/p[0]

    return model(C, G, p)


def split_24(C, G):
    """Split 24: the PySR's final equation, its code as written, with the constants fitted on this split's training bins."""
    p = np.array([-0.5551196299435142, 0.0062437908566606234])

    # PySR retracked30_cei_x10 on split 24 (rows in /home/dver/Documents/chemoeqmaster/chemoeqprimitive/data_retracked30, bins weighted equal): best hall-of-fame program by val score
    # score 0.068199 (val gain 0.074999 minus penalty), train gain 0.082460 bits/bin
    # 2 parameters, 48 syntax-tree nodes (chemoeq count)
    # equation (constants fitted on train): cei = C*G/((C + G*G)*(C*0.006243790856660623 + G) - 1*(-0.5551196299435142))


    def model(C, G, p):
        return C*G/(-p[0] + (C + G*G)*(C*p[1] + G))

    return model(C, G, p)


def split_25(C, G):
    """Split 25: the PySR's final equation, its code as written, with the constants fitted on this split's training bins."""
    p = np.array([-0.07415830302157038, 0.00010454578965405832, 0.005434975205737712])

    # PySR retracked30_cei_x10 on split 25 (rows in /home/dver/Documents/chemoeqmaster/chemoeqprimitive/data_retracked30, bins weighted equal): best hall-of-fame program by val score
    # score 0.080088 (val gain 0.088888 minus penalty), train gain 0.070243 bits/bin
    # 3 parameters, 58 syntax-tree nodes (chemoeq count)
    # equation (constants fitted on train): cei = tanh(G/(C*(G*0.00010454578965405832 + 0.005434975205737712) + G - 1*(-0.07415830302157038)))


    def model(C, G, p):
        return np.tanh(G/(C*(G*p[1] + p[2]) + G - p[0]))

    return model(C, G, p)


def split_26(C, G):
    """Split 26: the PySR's final equation, its code as written, with the constants fitted on this split's training bins."""
    p = np.array([-0.2629413582413828, 0.00011581453575980867, 0.007304699887272775])

    # PySR retracked30_cei_x10 on split 26 (rows in /home/dver/Documents/chemoeqmaster/chemoeqprimitive/data_retracked30, bins weighted equal): best hall-of-fame program by val score
    # score 0.065578 (val gain 0.074178 minus penalty), train gain 0.090458 bits/bin
    # 3 parameters, 56 syntax-tree nodes (chemoeq count)
    # equation (constants fitted on train): cei = (G + G)/(C*0.007304699887272775 + G*(C + C)*0.00011581453575980867 + G + G + G - 1*(-0.2629413582413828))


    def model(C, G, p):
        return (G + G)/(C*p[2] + G*p[1]*(C + C) + 3*G - p[0])

    return model(C, G, p)


def split_27(C, G):
    """Split 27: the PySR's final equation, its code as written, with the constants fitted on this split's training bins."""
    p = np.array([-132.7575469859186, 18.25441917756858, 196.9912007600479])

    # PySR retracked30_cei_x10 on split 27 (rows in /home/dver/Documents/chemoeqmaster/chemoeqprimitive/data_retracked30, bins weighted equal): best hall-of-fame program by val score
    # score 0.089199 (val gain 0.096899 minus penalty), train gain 0.078713 bits/bin
    # 3 parameters, 47 syntax-tree nodes (chemoeq count)
    # equation (constants fitted on train): cei = G*196.9912007600479/(18.25441917756858 - (-C + (-G - 132.7575469859186)*(G + G)))


    def model(C, G, p):
        return G*p[2]/(C + p[1] - (-G + p[0])*(G + G))

    return model(C, G, p)


def split_28(C, G):
    """Split 28: the PySR's final equation, its code as written, with the constants fitted on this split's training bins."""
    p = np.array([-42.838326890269464, 0.0015923614208943385, 0.5437007021443098])

    # PySR retracked30_cei_x10 on split 28 (rows in /home/dver/Documents/chemoeqmaster/chemoeqprimitive/data_retracked30, bins weighted equal): best hall-of-fame program by val score
    # score 0.071916 (val gain 0.082416 minus penalty), train gain 0.083335 bits/bin
    # 3 parameters, 75 syntax-tree nodes (chemoeq count)
    # equation (constants fitted on train): cei = tanh(G/((0.0015923614208943385*(C + C - (-(G*C*G*0.0015923614208943385 - G) - 42.838326890269464)))))*0.5437007021443098


    def model(C, G, p):
        return p[2]*np.tanh(G/(p[1]*(C*G**2*p[1] + 2*C - G - p[0])))

    return model(C, G, p)


def split_29(C, G):
    """Split 29: the PySR's final equation, its code as written, with the constants fitted on this split's training bins."""
    p = np.array([0.028647478867992546, 0.18832632474644215, 217.4953368307927])

    # PySR retracked30_cei_x10 on split 29 (rows in /home/dver/Documents/chemoeqmaster/chemoeqprimitive/data_retracked30, bins weighted equal): best hall-of-fame program by val score
    # score 0.111380 (val gain 0.120580 minus penalty), train gain 0.071750 bits/bin
    # 3 parameters, 62 syntax-tree nodes (chemoeq count)
    # equation (constants fitted on train): cei = tanh(G/(G + (G*C*0.028647478867992546 + C)/217.4953368307927 + 0.18832632474644215))


    def model(C, G, p):
        return np.tanh(G/(G + p[1] + (C*G*p[0] + C)/p[2]))

    return model(C, G, p)


MODELS = {0: split_0, 1: split_1, 2: split_2, 3: split_3, 4: split_4, 5: split_5, 6: split_6, 7: split_7, 8: split_8, 9: split_9, 10: split_10, 11: split_11, 12: split_12, 13: split_13, 14: split_14, 15: split_15, 16: split_16, 17: split_17, 18: split_18, 19: split_19, 20: split_20, 21: split_21, 22: split_22, 23: split_23, 24: split_24, 25: split_25, 26: split_26, 27: split_27, 28: split_28, 29: split_29}


def clip(cei):
    """As the search scored it."""
    return np.clip(cei, -0.995, 0.995)
```
