## Supplemental file 1 for "Understanding chemotaxis through AI-guided equation discovery from quantitative experimental data": S16_pysr_cei_complexity_penalty_x20.py

```
"""S16 Table as Python: PySR equations for CEI, complexity penalty ×20.

split_<r>(C, G) gives the predicted CEI of split r (30 splits: 0-29); C is the concentration in nM, G the
gradient in nM/um, both NumPy arrays (or numbers). Each function holds the program exactly as it was written,
called with its fitted constants p.
The search scored every prediction clipped to [-0.995, 0.995]; clip() below does the same.
"""
import math

import numpy as np


def split_0(C, G):
    """Split 0: the PySR's final equation, its code as written, with the constants fitted on this split's training bins."""
    p = np.array([0.006637462272274952, 0.06245986773148489])

    # PySR retracked30_cei_x20 on split 0 (rows in /home/dver/Documents/chemoeqmaster/chemoeqprimitive/data_retracked30, bins weighted equal): best hall-of-fame program by val score
    # score 0.075279 (val gain 0.087679 minus penalty), train gain 0.076931 bits/bin
    # 2 parameters, 42 syntax-tree nodes (chemoeq count)
    # equation (constants fitted on train): cei = G/(G + (C + G*(G + G))*0.006637462272274952 + 0.06245986773148489)


    def model(C, G, p):
        return G/(G + p[0]*(C + G*(G + G)) + p[1])

    return model(C, G, p)


def split_1(C, G):
    """Split 1: the PySR's final equation, its code as written, with the constants fitted on this split's training bins."""
    p = np.array([-0.0037501098930879436, -0.005300767730166786, -9.12767722013488])

    # PySR retracked30_cei_x20 on split 1 (rows in /home/dver/Documents/chemoeqmaster/chemoeqprimitive/data_retracked30, bins weighted equal): best hall-of-fame program by val score
    # score 0.058124 (val gain 0.073124 minus penalty), train gain 0.089516 bits/bin
    # 3 parameters, 45 syntax-tree nodes (chemoeq count)
    # equation (constants fitted on train): cei = G/((-0.005300767730166786)*(G/(-0.0037501098930879436) - (C + G*G) - 9.12767722013488))


    def model(C, G, p):
        return G/(p[1]*(G/p[0] + p[2] - (C + G*G)))

    return model(C, G, p)


def split_2(C, G):
    """Split 2: the PySR's final equation, its code as written, with the constants fitted on this split's training bins."""
    p = np.array([0.002861908070891782, 0.026622723779639205, 1.9181883115076346, 19.864116200515962])

    # PySR retracked30_cei_x20 on split 2 (rows in /home/dver/Documents/chemoeqmaster/chemoeqprimitive/data_retracked30, bins weighted equal): best hall-of-fame program by val score
    # score 0.049291 (val gain 0.070291 minus penalty), train gain 0.088221 bits/bin
    # 4 parameters, 65 syntax-tree nodes (chemoeq count)
    # equation (constants fitted on train): cei = tanh(G/(0.002861908070891782*(C*G*0.026622723779639205 + C + 19.864116200515962)))/1.9181883115076346


    def model(C, G, p):
        return np.tanh(G/(p[0]*(C*G*p[1] + C + p[3])))/p[2]

    return model(C, G, p)


def split_3(C, G):
    """Split 3: the PySR's final equation, its code as written, with the constants fitted on this split's training bins."""
    p = np.array([0.007026633083139504, 0.11189168753759786])

    # PySR retracked30_cei_x20 on split 3 (rows in /home/dver/Documents/chemoeqmaster/chemoeqprimitive/data_retracked30, bins weighted equal): best hall-of-fame program by val score
    # score 0.058323 (val gain 0.069923 minus penalty), train gain 0.074085 bits/bin
    # 2 parameters, 38 syntax-tree nodes (chemoeq count)
    # equation (constants fitted on train): cei = G/(G + (C + G*G)*0.007026633083139504 + 0.11189168753759786)


    def model(C, G, p):
        return G/(G + p[0]*(C + G*G) + p[1])

    return model(C, G, p)


def split_4(C, G):
    """Split 4: the PySR's final equation, its code as written, with the constants fitted on this split's training bins."""
    p = np.array([-0.18319038588247358, 0.00011419323146228174, 0.007086941965153928])

    # PySR retracked30_cei_x20 on split 4 (rows in /home/dver/Documents/chemoeqmaster/chemoeqprimitive/data_retracked30, bins weighted equal): best hall-of-fame program by val score
    # score 0.083029 (val gain 0.098629 minus penalty), train gain 0.083535 bits/bin
    # 3 parameters, 48 syntax-tree nodes (chemoeq count)
    # equation (constants fitted on train): cei = (G + G)/(C*(G*0.00011419323146228174 + 0.007086941965153928) + G + G - (-G - 0.18319038588247358))


    def model(C, G, p):
        return (G + G)/(C*(G*p[1] + p[2]) + 3*G - p[0])

    return model(C, G, p)


def split_5(C, G):
    """Split 5: the PySR's final equation, its code as written, with the constants fitted on this split's training bins."""
    p = np.array([-0.004041145167297141, -0.005653724097128825, 0.04221799259747318])

    # PySR retracked30_cei_x20 on split 5 (rows in /home/dver/Documents/chemoeqmaster/chemoeqprimitive/data_retracked30, bins weighted equal): best hall-of-fame program by val score
    # score 0.084960 (val gain 0.100360 minus penalty), train gain 0.067876 bits/bin
    # 3 parameters, 47 syntax-tree nodes (chemoeq count)
    # equation (constants fitted on train): cei = G/((-0.005653724097128825)*(-C - G*G + (G + 0.04221799259747318)/(-0.004041145167297141)))


    def model(C, G, p):
        return G/(p[1]*(-C - G*G + (G + p[2])/p[0]))

    return model(C, G, p)


def split_6(C, G):
    """Split 6: the PySR's final equation, its code as written, with the constants fitted on this split's training bins."""
    p = np.array([-0.005979808023173708, -8.072662681874757, 0.24032757677960245])

    # PySR retracked30_cei_x20 on split 6 (rows in /home/dver/Documents/chemoeqmaster/chemoeqprimitive/data_retracked30, bins weighted equal): best hall-of-fame program by val score
    # score 0.055349 (val gain 0.071549 minus penalty), train gain 0.095120 bits/bin
    # 3 parameters, 51 syntax-tree nodes (chemoeq count)
    # equation (constants fitted on train): cei = G/((G/(0.24032757677960245 - C) - 0.005979808023173708)*(-(C + G*G) - 8.072662681874757))


    def model(C, G, p):
        return G/((p[1] - (C + G*G))*(G/(-C + p[2]) + p[0]))

    return model(C, G, p)


def split_7(C, G):
    """Split 7: the PySR's final equation, its code as written, with the constants fitted on this split's training bins."""
    p = np.array([0.0040612726734295425, 0.3669334665535659, 1.3639487811138002])

    # PySR retracked30_cei_x20 on split 7 (rows in /home/dver/Documents/chemoeqmaster/chemoeqprimitive/data_retracked30, bins weighted equal): best hall-of-fame program by val score
    # score 0.078215 (val gain 0.094815 minus penalty), train gain 0.074063 bits/bin
    # 3 parameters, 53 syntax-tree nodes (chemoeq count)
    # equation (constants fitted on train): cei = C*G/(1.3639487811138002*(C*(G + (C + G*G)*0.004061272673429542) + 0.3669334665535659))


    def model(C, G, p):
        return C*G/(p[2]*(C*(G + p[0]*(C + G*G)) + p[1]))

    return model(C, G, p)


def split_8(C, G):
    """Split 8: the PySR's final equation, its code as written, with the constants fitted on this split's training bins."""
    p = np.array([-27.618963679993218, -32.919110139962974, 130.67007988566976])

    # PySR retracked30_cei_x20 on split 8 (rows in /home/dver/Documents/chemoeqmaster/chemoeqprimitive/data_retracked30, bins weighted equal): best hall-of-fame program by val score
    # score 0.092944 (val gain 0.109744 minus penalty), train gain 0.075643 bits/bin
    # 3 parameters, 54 syntax-tree nodes (chemoeq count)
    # equation (constants fitted on train): cei = (G + G)/(G + G + G + (C - (C*G/(-32.919110139962974) - 27.618963679993218))/130.67007988566976)


    def model(C, G, p):
        return (G + G)/(3*G + (-C*G/p[1] + C - p[0])/p[2])

    return model(C, G, p)


def split_9(C, G):
    """Split 9: the PySR's final equation, its code as written, with the constants fitted on this split's training bins."""
    p = np.array([-0.2017757038583387, 0.0053652869965462625])

    # PySR retracked30_cei_x20 on split 9 (rows in /home/dver/Documents/chemoeqmaster/chemoeqprimitive/data_retracked30, bins weighted equal): best hall-of-fame program by val score
    # score 0.063939 (val gain 0.077139 minus penalty), train gain 0.087328 bits/bin
    # 2 parameters, 46 syntax-tree nodes (chemoeq count)
    # equation (constants fitted on train): cei = G/(G + (C + (G + G)*(G + G))*0.005365286996546263 - 1*(-0.2017757038583387))


    def model(C, G, p):
        return G/(G - p[0] + p[1]*(C + (G + G)*(G + G)))

    return model(C, G, p)


def split_10(C, G):
    """Split 10: the PySR's final equation, its code as written, with the constants fitted on this split's training bins."""
    p = np.array([0.00556824975973934, 0.19833126175823712])

    # PySR retracked30_cei_x20 on split 10 (rows in /home/dver/Documents/chemoeqmaster/chemoeqprimitive/data_retracked30, bins weighted equal): best hall-of-fame program by val score
    # score 0.061156 (val gain 0.074356 minus penalty), train gain 0.079415 bits/bin
    # 2 parameters, 46 syntax-tree nodes (chemoeq count)
    # equation (constants fitted on train): cei = G/(G + (C + G*(G + G + G))*0.00556824975973934 + 0.19833126175823712)


    def model(C, G, p):
        return G/(G + p[0]*(C + G*(G + G + G)) + p[1])

    return model(C, G, p)


def split_11(C, G):
    """Split 11: the PySR's final equation, its code as written, with the constants fitted on this split's training bins."""
    p = np.array([-0.003685408926388853, -0.068237138172363, -0.6577079651724628, 0.00012319386889371334])

    # PySR retracked30_cei_x20 on split 11 (rows in /home/dver/Documents/chemoeqmaster/chemoeqprimitive/data_retracked30, bins weighted equal): best hall-of-fame program by val score
    # score 0.064220 (val gain 0.083020 minus penalty), train gain 0.078029 bits/bin
    # 4 parameters, 54 syntax-tree nodes (chemoeq count)
    # equation (constants fitted on train): cei = G/(-C*(-0.00012319386889371334*G - 0.003685408926388853) + (-G - 0.068237138172363)/(-0.6577079651724628))


    def model(C, G, p):
        return G/(-C*(-G*p[3] + p[0]) + (-G + p[1])/p[2])

    return model(C, G, p)


def split_12(C, G):
    """Split 12: the PySR's final equation, its code as written, with the constants fitted on this split's training bins."""
    p = np.array([0.0045891339721383356, 0.04065690897564216, 315.8604271638099])

    # PySR retracked30_cei_x20 on split 12 (rows in /home/dver/Documents/chemoeqmaster/chemoeqprimitive/data_retracked30, bins weighted equal): best hall-of-fame program by val score
    # score 0.075224 (val gain 0.090024 minus penalty), train gain 0.075372 bits/bin
    # 3 parameters, 44 syntax-tree nodes (chemoeq count)
    # equation (constants fitted on train): cei = G/(0.0045891339721383356*(C + (G + 0.04065690897564216)*(G + G + G + 315.8604271638099)))


    def model(C, G, p):
        return G/(p[0]*(C + (G + p[1])*(3*G + p[2])))

    return model(C, G, p)


def split_13(C, G):
    """Split 13: the PySR's final equation, its code as written, with the constants fitted on this split's training bins."""
    p = np.array([-0.15519196564249685, 0.005785456508683882])

    # PySR retracked30_cei_x20 on split 13 (rows in /home/dver/Documents/chemoeqmaster/chemoeqprimitive/data_retracked30, bins weighted equal): best hall-of-fame program by val score
    # score 0.057980 (val gain 0.071180 minus penalty), train gain 0.086497 bits/bin
    # 2 parameters, 46 syntax-tree nodes (chemoeq count)
    # equation (constants fitted on train): cei = G/(G - (-0.005785456508683882*(C + (G + G)*(G + G)) - 0.15519196564249685))


    def model(C, G, p):
        return G/(G - p[0] + p[1]*(C + (G + G)*(G + G)))

    return model(C, G, p)


def split_14(C, G):
    """Split 14: the PySR's final equation, its code as written, with the constants fitted on this split's training bins."""
    p = np.array([0.0065413739471688135, 0.19646877983216837])

    # PySR retracked30_cei_x20 on split 14 (rows in /home/dver/Documents/chemoeqmaster/chemoeqprimitive/data_retracked30, bins weighted equal): best hall-of-fame program by val score
    # score 0.084233 (val gain 0.095833 minus penalty), train gain 0.077611 bits/bin
    # 2 parameters, 38 syntax-tree nodes (chemoeq count)
    # equation (constants fitted on train): cei = G/(G + (C + G*G)*0.0065413739471688135 + 0.19646877983216837)


    def model(C, G, p):
        return G/(G + p[0]*(C + G*G) + p[1])

    return model(C, G, p)


def split_15(C, G):
    """Split 15: the PySR's final equation, its code as written, with the constants fitted on this split's training bins."""
    p = np.array([-0.15372990593975583, -143.4283746649309])

    # PySR retracked30_cei_x20 on split 15 (rows in /home/dver/Documents/chemoeqmaster/chemoeqprimitive/data_retracked30, bins weighted equal): best hall-of-fame program by val score
    # score 0.065138 (val gain 0.077538 minus penalty), train gain 0.086569 bits/bin
    # 2 parameters, 42 syntax-tree nodes (chemoeq count)
    # equation (constants fitted on train): cei = G/(G - (C + G*(G + G))/(-143.4283746649309) - 1*(-0.15372990593975583))


    def model(C, G, p):
        return G/(G - p[0] - (C + G*(G + G))/p[1])

    return model(C, G, p)


def split_16(C, G):
    """Split 16: the PySR's final equation, its code as written, with the constants fitted on this split's training bins."""
    p = np.array([-0.04443977799202111, 0.003954130609976256, 0.005361173325436061])

    # PySR retracked30_cei_x20 on split 16 (rows in /home/dver/Documents/chemoeqmaster/chemoeqprimitive/data_retracked30, bins weighted equal): best hall-of-fame program by val score
    # score 0.065162 (val gain 0.080562 minus penalty), train gain 0.085782 bits/bin
    # 3 parameters, 47 syntax-tree nodes (chemoeq count)
    # equation (constants fitted on train): cei = G/(0.005361173325436061*(C - (-G*G + (-G - 0.04443977799202111)/0.003954130609976256)))


    def model(C, G, p):
        return G/(p[2]*(C + G*G - (-G + p[0])/p[1]))

    return model(C, G, p)


def split_17(C, G):
    """Split 17: the PySR's final equation, its code as written, with the constants fitted on this split's training bins."""
    p = np.array([0.006322179889110624, 0.20109205741948225])

    # PySR retracked30_cei_x20 on split 17 (rows in /home/dver/Documents/chemoeqmaster/chemoeqprimitive/data_retracked30, bins weighted equal): best hall-of-fame program by val score
    # score 0.078223 (val gain 0.091823 minus penalty), train gain 0.075088 bits/bin
    # 2 parameters, 48 syntax-tree nodes (chemoeq count)
    # equation (constants fitted on train): cei = G/(0.20109205741948225 - (-G + (-C - G*(G + G) + G)*0.006322179889110624))


    def model(C, G, p):
        return G/(G - p[0]*(-C - G*(G + G) + G) + p[1])

    return model(C, G, p)


def split_18(C, G):
    """Split 18: the PySR's final equation, its code as written, with the constants fitted on this split's training bins."""
    p = np.array([0.00372366200872017, 0.004997887642882921, 0.03985830997919964])

    # PySR retracked30_cei_x20 on split 18 (rows in /home/dver/Documents/chemoeqmaster/chemoeqprimitive/data_retracked30, bins weighted equal): best hall-of-fame program by val score
    # score 0.045537 (val gain 0.061337 minus penalty), train gain 0.092024 bits/bin
    # 3 parameters, 49 syntax-tree nodes (chemoeq count)
    # equation (constants fitted on train): cei = G/(0.004997887642882921*(C + G*(G + G) + (G + 0.03985830997919964)/0.00372366200872017))


    def model(C, G, p):
        return G/(p[1]*(C + G*(G + G) + (G + p[2])/p[0]))

    return model(C, G, p)


def split_19(C, G):
    """Split 19: the PySR's final equation, its code as written, with the constants fitted on this split's training bins."""
    p = np.array([0.0028230108710429183, 0.058187906997132235, 3.639964023253532e-07])

    # PySR retracked30_cei_x20 on split 19 (rows in /home/dver/Documents/chemoeqmaster/chemoeqprimitive/data_retracked30, bins weighted equal): best hall-of-fame program by val score
    # score 0.087778 (val gain 0.102578 minus penalty), train gain 0.070885 bits/bin
    # 3 parameters, 44 syntax-tree nodes (chemoeq count)
    # equation (constants fitted on train): cei = G/(C*(C*3.639964023253532e-7 + 0.0028230108710429183) + G + G + 0.058187906997132235)


    def model(C, G, p):
        return G/(C*(C*p[2] + p[0]) + 2*G + p[1])

    return model(C, G, p)


def split_20(C, G):
    """Split 20: the PySR's final equation, its code as written, with the constants fitted on this split's training bins."""
    p = np.array([-0.0054064933304441365, 0.17946229119452292])

    # PySR retracked30_cei_x20 on split 20 (rows in /home/dver/Documents/chemoeqmaster/chemoeqprimitive/data_retracked30, bins weighted equal): best hall-of-fame program by val score
    # score 0.056091 (val gain 0.069291 minus penalty), train gain 0.092129 bits/bin
    # 2 parameters, 46 syntax-tree nodes (chemoeq count)
    # equation (constants fitted on train): cei = G/(G - ((C + (G + G)*(G + G))*(-0.0054064933304441365) - 1*0.17946229119452292))


    def model(C, G, p):
        return G/(G - p[0]*(C + (G + G)*(G + G)) + p[1])

    return model(C, G, p)


def split_21(C, G):
    """Split 21: the PySR's final equation, its code as written, with the constants fitted on this split's training bins."""
    p = np.array([0.004745163641508141, 0.05151134410257627])

    # PySR retracked30_cei_x20 on split 21 (rows in /home/dver/Documents/chemoeqmaster/chemoeqprimitive/data_retracked30, bins weighted equal): best hall-of-fame program by val score
    # score 0.069820 (val gain 0.080420 minus penalty), train gain 0.069507 bits/bin
    # 2 parameters, 33 syntax-tree nodes (chemoeq count)
    # equation (constants fitted on train): cei = G/(C*0.004745163641508141 + G + G + 0.05151134410257627)


    def model(C, G, p):
        return G/(C*p[0] + 2*G + p[1])

    return model(C, G, p)


def split_22(C, G):
    """Split 22: the PySR's final equation, its code as written, with the constants fitted on this split's training bins."""
    p = np.array([0.005622730335051073, 0.10295283539601444])

    # PySR retracked30_cei_x20 on split 22 (rows in /home/dver/Documents/chemoeqmaster/chemoeqprimitive/data_retracked30, bins weighted equal): best hall-of-fame program by val score
    # score 0.082078 (val gain 0.095278 minus penalty), train gain 0.083625 bits/bin
    # 2 parameters, 46 syntax-tree nodes (chemoeq count)
    # equation (constants fitted on train): cei = G/(G + (C + (G + G)*(G + G))*0.005622730335051073 + 0.10295283539601444)


    def model(C, G, p):
        return G/(G + p[0]*(C + (G + G)*(G + G)) + p[1])

    return model(C, G, p)


def split_23(C, G):
    """Split 23: the PySR's final equation, its code as written, with the constants fitted on this split's training bins."""
    p = np.array([0.010138353952632937, 0.14664527284369566])

    # PySR retracked30_cei_x20 on split 23 (rows in /home/dver/Documents/chemoeqmaster/chemoeqprimitive/data_retracked30, bins weighted equal): best hall-of-fame program by val score
    # score 0.077481 (val gain 0.090481 minus penalty), train gain 0.081807 bits/bin
    # 2 parameters, 45 syntax-tree nodes (chemoeq count)
    # equation (constants fitted on train): cei = (G + G)/(G + G + G + (C + G*G)*0.010138353952632937 + 0.14664527284369566)


    def model(C, G, p):
        return (G + G)/(3*G + p[0]*(C + G*G) + p[1])

    return model(C, G, p)


def split_24(C, G):
    """Split 24: the PySR's final equation, its code as written, with the constants fitted on this split's training bins."""
    p = np.array([0.006328116156391311, 0.08971147287805932])

    # PySR retracked30_cei_x20 on split 24 (rows in /home/dver/Documents/chemoeqmaster/chemoeqprimitive/data_retracked30, bins weighted equal): best hall-of-fame program by val score
    # score 0.062219 (val gain 0.074619 minus penalty), train gain 0.081558 bits/bin
    # 2 parameters, 42 syntax-tree nodes (chemoeq count)
    # equation (constants fitted on train): cei = G/(G + (C + G*(G + G))*0.006328116156391311 + 0.08971147287805932)


    def model(C, G, p):
        return G/(G + p[0]*(C + G*(G + G)) + p[1])

    return model(C, G, p)


def split_25(C, G):
    """Split 25: the PySR's final equation, its code as written, with the constants fitted on this split's training bins."""
    p = np.array([0.005573646498910663, 0.08002631656509872])

    # PySR retracked30_cei_x20 on split 25 (rows in /home/dver/Documents/chemoeqmaster/chemoeqprimitive/data_retracked30, bins weighted equal): best hall-of-fame program by val score
    # score 0.072281 (val gain 0.085481 minus penalty), train gain 0.068865 bits/bin
    # 2 parameters, 46 syntax-tree nodes (chemoeq count)
    # equation (constants fitted on train): cei = G/(G + (C + (G + G)*(G + G))*0.005573646498910663 + 0.08002631656509872)


    def model(C, G, p):
        return G/(G + p[0]*(C + (G + G)*(G + G)) + p[1])

    return model(C, G, p)


def split_26(C, G):
    """Split 26: the PySR's final equation, its code as written, with the constants fitted on this split's training bins."""
    p = np.array([0.007151474750932225, 0.18883385347367282])

    # PySR retracked30_cei_x20 on split 26 (rows in /home/dver/Documents/chemoeqmaster/chemoeqprimitive/data_retracked30, bins weighted equal): best hall-of-fame program by val score
    # score 0.059579 (val gain 0.071179 minus penalty), train gain 0.083925 bits/bin
    # 2 parameters, 38 syntax-tree nodes (chemoeq count)
    # equation (constants fitted on train): cei = G/(G + (C + G*G)*0.007151474750932225 + 0.18883385347367282)


    def model(C, G, p):
        return G/(G + p[0]*(C + G*G) + p[1])

    return model(C, G, p)


def split_27(C, G):
    """Split 27: the PySR's final equation, its code as written, with the constants fitted on this split's training bins."""
    p = np.array([-0.00575910945360074, -10.679681804112729, 0.7110291688445162])

    # PySR retracked30_cei_x20 on split 27 (rows in /home/dver/Documents/chemoeqmaster/chemoeqprimitive/data_retracked30, bins weighted equal): best hall-of-fame program by val score
    # score 0.080600 (val gain 0.096400 minus penalty), train gain 0.078614 bits/bin
    # 3 parameters, 49 syntax-tree nodes (chemoeq count)
    # equation (constants fitted on train): cei = G/((C - (-G*G - 10.679681804112729))*(G/(C - 1*0.7110291688445162) - 1*(-0.00575910945360074)))


    def model(C, G, p):
        return G/((G/(C - p[2]) - p[0])*(C + G*G - p[1]))

    return model(C, G, p)


def split_28(C, G):
    """Split 28: the PySR's final equation, its code as written, with the constants fitted on this split's training bins."""
    p = np.array([0.004593971111042626, 7.939477943998881])

    # PySR retracked30_cei_x20 on split 28 (rows in /home/dver/Documents/chemoeqmaster/chemoeqprimitive/data_retracked30, bins weighted equal): best hall-of-fame program by val score
    # score 0.065324 (val gain 0.075924 minus penalty), train gain 0.073449 bits/bin
    # 2 parameters, 33 syntax-tree nodes (chemoeq count)
    # equation (constants fitted on train): cei = G/(G + G + (C + 7.939477943998881)*0.004593971111042626)


    def model(C, G, p):
        return G/(2*G + p[0]*(C + p[1]))

    return model(C, G, p)


def split_29(C, G):
    """Split 29: the PySR's final equation, its code as written, with the constants fitted on this split's training bins."""
    p = np.array([-0.16865237666406502, 0.005300511060642837])

    # PySR retracked30_cei_x20 on split 29 (rows in /home/dver/Documents/chemoeqmaster/chemoeqprimitive/data_retracked30, bins weighted equal): best hall-of-fame program by val score
    # score 0.103910 (val gain 0.117110 minus penalty), train gain 0.069805 bits/bin
    # 2 parameters, 46 syntax-tree nodes (chemoeq count)
    # equation (constants fitted on train): cei = G/(G + (C + (G + G)*(G + G))*0.005300511060642837 - 1*(-0.16865237666406502))


    def model(C, G, p):
        return G/(G - p[0] + p[1]*(C + (G + G)*(G + G)))

    return model(C, G, p)


MODELS = {0: split_0, 1: split_1, 2: split_2, 3: split_3, 4: split_4, 5: split_5, 6: split_6, 7: split_7, 8: split_8, 9: split_9, 10: split_10, 11: split_11, 12: split_12, 13: split_13, 14: split_14, 15: split_15, 16: split_16, 17: split_17, 18: split_18, 19: split_19, 20: split_20, 21: split_21, 22: split_22, 23: split_23, 24: split_24, 25: split_25, 26: split_26, 27: split_27, 28: split_28, 29: split_29}


def clip(cei):
    """As the search scored it."""
    return np.clip(cei, -0.995, 0.995)
```
