## Supplemental file 1 for "Understanding chemotaxis through AI-guided equation discovery from quantitative experimental data": S17_pysr_cei_complexity_penalty_x30.py

```
"""S17 Table as Python: PySR equations for CEI, complexity penalty ×30.

split_<r>(C, G) gives the predicted CEI of split r (30 splits: 0-29); C is the concentration in nM, G the
gradient in nM/um, both NumPy arrays (or numbers). Each function holds the program exactly as it was written,
called with its fitted constants p.
The search scored every prediction clipped to [-0.995, 0.995]; clip() below does the same.
"""
import math

import numpy as np


def split_0(C, G):
    """Split 0: the PySR's final equation, its code as written, with the constants fitted on this split's training bins."""
    p = np.array([-0.0031281099082952134, -0.01789440338332168, 0.5795985748171719])

    # PySR retracked30_cei_x30 on split 0 (rows in /home/dver/Documents/chemoeqmaster/chemoeqprimitive/data_retracked30, bins weighted equal): best hall-of-fame program by val score
    # score 0.062948 (val gain 0.083648 minus penalty), train gain 0.072164 bits/bin
    # 3 parameters, 39 syntax-tree nodes (chemoeq count)
    # equation (constants fitted on train): cei = G*0.5795985748171719/(-(-0.0031281099082952134)*C + G - 1*(-0.01789440338332168))


    def model(C, G, p):
        return G*p[2]/(-C*p[0] + G - p[1])

    return model(C, G, p)


def split_1(C, G):
    """Split 1: the PySR's final equation, its code as written, with the constants fitted on this split's training bins."""
    p = np.array([0.006857582057618308, 0.11111393484679909])

    # PySR retracked30_cei_x30 on split 1 (rows in /home/dver/Documents/chemoeqmaster/chemoeqprimitive/data_retracked30, bins weighted equal): best hall-of-fame program by val score
    # score 0.054468 (val gain 0.073068 minus penalty), train gain 0.087146 bits/bin
    # 2 parameters, 42 syntax-tree nodes (chemoeq count)
    # equation (constants fitted on train): cei = G/(G + (C + G*(G + G))*0.006857582057618308 + 0.11111393484679909)


    def model(C, G, p):
        return G/(G + p[0]*(C + G*(G + G)) + p[1])

    return model(C, G, p)


def split_2(C, G):
    """Split 2: the PySR's final equation, its code as written, with the constants fitted on this split's training bins."""
    p = np.array([-0.007218997628293472, -24.22115907414055])

    # PySR retracked30_cei_x30 on split 2 (rows in /home/dver/Documents/chemoeqmaster/chemoeqprimitive/data_retracked30, bins weighted equal): best hall-of-fame program by val score
    # score 0.048421 (val gain 0.065821 minus penalty), train gain 0.081368 bits/bin
    # 2 parameters, 38 syntax-tree nodes (chemoeq count)
    # equation (constants fitted on train): cei = G/(G - (-0.007218997628293472)*(C - (-G*G - 24.22115907414055)))


    def model(C, G, p):
        return G/(G - p[0]*(C + G*G - p[1]))

    return model(C, G, p)


def split_3(C, G):
    """Split 3: the PySR's final equation, its code as written, with the constants fitted on this split's training bins."""
    p = np.array([-0.11189155902680617, 0.0070266356305569546])

    # PySR retracked30_cei_x30 on split 3 (rows in /home/dver/Documents/chemoeqmaster/chemoeqprimitive/data_retracked30, bins weighted equal): best hall-of-fame program by val score
    # score 0.052523 (val gain 0.069923 minus penalty), train gain 0.074085 bits/bin
    # 2 parameters, 38 syntax-tree nodes (chemoeq count)
    # equation (constants fitted on train): cei = G/(G + (C + G*G)*0.0070266356305569546 - 1*(-0.11189155902680617))


    def model(C, G, p):
        return G/(G - p[0] + p[1]*(C + G*G))

    return model(C, G, p)


def split_4(C, G):
    """Split 4: the PySR's final equation, its code as written, with the constants fitted on this split's training bins."""
    p = np.array([158.07322474217398, 26.33382287483654])

    # PySR retracked30_cei_x30 on split 4 (rows in /home/dver/Documents/chemoeqmaster/chemoeqprimitive/data_retracked30, bins weighted equal): best hall-of-fame program by val score
    # score 0.076041 (val gain 0.094641 minus penalty), train gain 0.081183 bits/bin
    # 2 parameters, 42 syntax-tree nodes (chemoeq count)
    # equation (constants fitted on train): cei = G/(G + (C + G*(G + G) + 26.33382287483654)/158.07322474217398)


    def model(C, G, p):
        return G/(G + (C + G*(G + G) + p[1])/p[0])

    return model(C, G, p)


def split_5(C, G):
    """Split 5: the PySR's final equation, its code as written, with the constants fitted on this split's training bins."""
    p = np.array([-15.451371303173302, -248.93940990057982, -95.05386892068356])

    # PySR retracked30_cei_x30 on split 5 (rows in /home/dver/Documents/chemoeqmaster/chemoeqprimitive/data_retracked30, bins weighted equal): best hall-of-fame program by val score
    # score 0.077319 (val gain 0.101319 minus penalty), train gain 0.068884 bits/bin
    # 3 parameters, 50 syntax-tree nodes (chemoeq count)
    # equation (constants fitted on train): cei = (G + G)*(-95.05386892068356)/(-C - G*(G + G + G - 1*(-248.93940990057982)) - 15.451371303173302)


    def model(C, G, p):
        return p[2]*(G + G)/(-C - G*(3*G - p[1]) + p[0])

    return model(C, G, p)


def split_6(C, G):
    """Split 6: the PySR's final equation, its code as written, with the constants fitted on this split's training bins."""
    p = np.array([-0.005155748033775855, 0.003352933532604731, 0.0034487720458156266])

    # PySR retracked30_cei_x30 on split 6 (rows in /home/dver/Documents/chemoeqmaster/chemoeqprimitive/data_retracked30, bins weighted equal): best hall-of-fame program by val score
    # score 0.046898 (val gain 0.072098 minus penalty), train gain 0.093900 bits/bin
    # 3 parameters, 54 syntax-tree nodes (chemoeq count)
    # equation (constants fitted on train): cei = G*G/(G*(G - (G - 0.005155748033775855))*(C + G*G + G/0.0034487720458156266) + 0.003352933532604731)


    def model(C, G, p):
        return G**2/(-G*p[0]*(C + G*G + G/p[2]) + p[1])

    return model(C, G, p)


def split_7(C, G):
    """Split 7: the PySR's final equation, its code as written, with the constants fitted on this split's training bins."""
    p = np.array([-0.0032371603941642223, 0.25965804467659814, 0.2892373103554352])

    # PySR retracked30_cei_x30 on split 7 (rows in /home/dver/Documents/chemoeqmaster/chemoeqprimitive/data_retracked30, bins weighted equal): best hall-of-fame program by val score
    # score 0.069515 (val gain 0.097415 minus penalty), train gain 0.076974 bits/bin
    # 3 parameters, 63 syntax-tree nodes (chemoeq count)
    # equation (constants fitted on train): cei = (G + G)*exp((C/(G + G + 0.2892373103554352) + G + G)*(-0.0032371603941642223))/(G + G + G + 0.25965804467659814)


    def model(C, G, p):
        return (G + G)*np.exp(p[0]*(C/(2*G + p[2]) + 2*G))/(3*G + p[1])

    return model(C, G, p)


def split_8(C, G):
    """Split 8: the PySR's final equation, its code as written, with the constants fitted on this split's training bins."""
    p = np.array([0.005497104162249632, 0.178729360757477])

    # PySR retracked30_cei_x30 on split 8 (rows in /home/dver/Documents/chemoeqmaster/chemoeqprimitive/data_retracked30, bins weighted equal): best hall-of-fame program by val score
    # score 0.084255 (val gain 0.104055 minus penalty), train gain 0.073520 bits/bin
    # 2 parameters, 46 syntax-tree nodes (chemoeq count)
    # equation (constants fitted on train): cei = G/(G + (C + (G + G)*(G + G))*0.005497104162249632 + 0.178729360757477)


    def model(C, G, p):
        return G/(G + p[0]*(C + (G + G)*(G + G)) + p[1])

    return model(C, G, p)


def split_9(C, G):
    """Split 9: the PySR's final equation, its code as written, with the constants fitted on this split's training bins."""
    p = np.array([164.66436739782404, 30.72532952020179])

    # PySR retracked30_cei_x30 on split 9 (rows in /home/dver/Documents/chemoeqmaster/chemoeqprimitive/data_retracked30, bins weighted equal): best hall-of-fame program by val score
    # score 0.057557 (val gain 0.076157 minus penalty), train gain 0.086358 bits/bin
    # 2 parameters, 42 syntax-tree nodes (chemoeq count)
    # equation (constants fitted on train): cei = G/(G + (C + G*(G + G) + 30.72532952020179)/164.66436739782404)


    def model(C, G, p):
        return G/(G + (C + G*(G + G) + p[1])/p[0])

    return model(C, G, p)


def split_10(C, G):
    """Split 10: the PySR's final equation, its code as written, with the constants fitted on this split's training bins."""
    p = np.array([0.003991453560135142, 18.070592234041346, 183.87206339894382])

    # PySR retracked30_cei_x30 on split 10 (rows in /home/dver/Documents/chemoeqmaster/chemoeqprimitive/data_retracked30, bins weighted equal): best hall-of-fame program by val score
    # score 0.052738 (val gain 0.075238 minus penalty), train gain 0.079923 bits/bin
    # 3 parameters, 45 syntax-tree nodes (chemoeq count)
    # equation (constants fitted on train): cei = G*183.87206339894382/(C + G*G + G/0.003991453560135142 + 18.070592234041346)


    def model(C, G, p):
        return G*p[2]/(C + G*G + G/p[0] + p[1])

    return model(C, G, p)


def split_11(C, G):
    """Split 11: the PySR's final equation, its code as written, with the constants fitted on this split's training bins."""
    p = np.array([0.007276730591027626, 0.1848689963930163])

    # PySR retracked30_cei_x30 on split 11 (rows in /home/dver/Documents/chemoeqmaster/chemoeqprimitive/data_retracked30, bins weighted equal): best hall-of-fame program by val score
    # score 0.059499 (val gain 0.076899 minus penalty), train gain 0.071536 bits/bin
    # 2 parameters, 38 syntax-tree nodes (chemoeq count)
    # equation (constants fitted on train): cei = G/(G + (C + G*G)*0.007276730591027626 + 0.1848689963930163)


    def model(C, G, p):
        return G/(G + p[0]*(C + G*G) + p[1])

    return model(C, G, p)


def split_12(C, G):
    """Split 12: the PySR's final equation, its code as written, with the constants fitted on this split's training bins."""
    p = np.array([0.002784045498674613, 0.06376329954708279, 6.0881853844509516e-05])

    # PySR retracked30_cei_x30 on split 12 (rows in /home/dver/Documents/chemoeqmaster/chemoeqprimitive/data_retracked30, bins weighted equal): best hall-of-fame program by val score
    # score 0.068160 (val gain 0.091860 minus penalty), train gain 0.076895 bits/bin
    # 3 parameters, 49 syntax-tree nodes (chemoeq count)
    # equation (constants fitted on train): cei = G/(G + G + (C*0.002784045498674613 + 0.06376329954708279)*exp(C*6.088185384450952e-5))


    def model(C, G, p):
        return G/(2*G + (C*p[0] + p[1])*np.exp(C*p[2]))

    return model(C, G, p)


def split_13(C, G):
    """Split 13: the PySR's final equation, its code as written, with the constants fitted on this split's training bins."""
    p = np.array([-21.200980498944965, 153.7000953808784])

    # PySR retracked30_cei_x30 on split 13 (rows in /home/dver/Documents/chemoeqmaster/chemoeqprimitive/data_retracked30, bins weighted equal): best hall-of-fame program by val score
    # score 0.051542 (val gain 0.070142 minus penalty), train gain 0.085630 bits/bin
    # 2 parameters, 42 syntax-tree nodes (chemoeq count)
    # equation (constants fitted on train): cei = G/(G + (C + G*(G + G) - 1*(-21.200980498944965))/153.7000953808784)


    def model(C, G, p):
        return G/(G + (C + G*(G + G) - p[0])/p[1])

    return model(C, G, p)


def split_14(C, G):
    """Split 14: the PySR's final equation, its code as written, with the constants fitted on this split's training bins."""
    p = np.array([0.0065406809572479095, 0.1957325738955721])

    # PySR retracked30_cei_x30 on split 14 (rows in /home/dver/Documents/chemoeqmaster/chemoeqprimitive/data_retracked30, bins weighted equal): best hall-of-fame program by val score
    # score 0.077857 (val gain 0.096457 minus penalty), train gain 0.080286 bits/bin
    # 2 parameters, 42 syntax-tree nodes (chemoeq count)
    # equation (constants fitted on train): cei = G/(G + (C + G*(G + G))*0.0065406809572479095 + 0.1957325738955721)


    def model(C, G, p):
        return G/(G + p[0]*(C + G*(G + G)) + p[1])

    return model(C, G, p)


def split_15(C, G):
    """Split 15: the PySR's final equation, its code as written, with the constants fitted on this split's training bins."""
    p = np.array([-0.006304759493275065, -0.17609027902008184])

    # PySR retracked30_cei_x30 on split 15 (rows in /home/dver/Documents/chemoeqmaster/chemoeqprimitive/data_retracked30, bins weighted equal): best hall-of-fame program by val score
    # score 0.057119 (val gain 0.077519 minus penalty), train gain 0.086793 bits/bin
    # 2 parameters, 48 syntax-tree nodes (chemoeq count)
    # equation (constants fitted on train): cei = G/(G - (-(-0.006304759493275065)*(-C - G*(G + G) + G) - 0.17609027902008184))


    def model(C, G, p):
        return G/(G + p[0]*(-C - G*(G + G) + G) - p[1])

    return model(C, G, p)


def split_16(C, G):
    """Split 16: the PySR's final equation, its code as written, with the constants fitted on this split's training bins."""
    p = np.array([-0.9953405041827709, 0.03749119761381238])

    # PySR retracked30_cei_x30 on split 16 (rows in /home/dver/Documents/chemoeqmaster/chemoeqprimitive/data_retracked30, bins weighted equal): best hall-of-fame program by val score
    # score 0.057471 (val gain 0.075471 minus penalty), train gain 0.078793 bits/bin
    # 2 parameters, 40 syntax-tree nodes (chemoeq count)
    # equation (constants fitted on train): cei = G/(C + G - (-0.9953405041827709)*(-C + G) + 0.03749119761381238)


    def model(C, G, p):
        return G/(C + G - p[0]*(-C + G) + p[1])

    return model(C, G, p)


def split_17(C, G):
    """Split 17: the PySR's final equation, its code as written, with the constants fitted on this split's training bins."""
    p = np.array([0.0038483453914995576, 0.0053331702855790915, 0.06877668729117023])

    # PySR retracked30_cei_x30 on split 17 (rows in /home/dver/Documents/chemoeqmaster/chemoeqprimitive/data_retracked30, bins weighted equal): best hall-of-fame program by val score
    # score 0.070238 (val gain 0.092738 minus penalty), train gain 0.076200 bits/bin
    # 3 parameters, 45 syntax-tree nodes (chemoeq count)
    # equation (constants fitted on train): cei = G/(0.005333170285579092*(C + G*G + (G + 0.06877668729117023)/0.0038483453914995576))


    def model(C, G, p):
        return G/(p[1]*(C + G*G + (G + p[2])/p[0]))

    return model(C, G, p)


def split_18(C, G):
    """Split 18: the PySR's final equation, its code as written, with the constants fitted on this split's training bins."""
    p = np.array([0.005826077353926339, 0.11617721715068975])

    # PySR retracked30_cei_x30 on split 18 (rows in /home/dver/Documents/chemoeqmaster/chemoeqprimitive/data_retracked30, bins weighted equal): best hall-of-fame program by val score
    # score 0.042019 (val gain 0.061819 minus penalty), train gain 0.090116 bits/bin
    # 2 parameters, 46 syntax-tree nodes (chemoeq count)
    # equation (constants fitted on train): cei = G/(G + (C + (G + G)*(G + G))*0.005826077353926339 + 0.11617721715068975)


    def model(C, G, p):
        return G/(G + p[0]*(C + (G + G)*(G + G)) + p[1])

    return model(C, G, p)


def split_19(C, G):
    """Split 19: the PySR's final equation, its code as written, with the constants fitted on this split's training bins."""
    p = np.array([0.006462092337439408, 0.11031597263605514])

    # PySR retracked30_cei_x30 on split 19 (rows in /home/dver/Documents/chemoeqmaster/chemoeqprimitive/data_retracked30, bins weighted equal): best hall-of-fame program by val score
    # score 0.079923 (val gain 0.098523 minus penalty), train gain 0.067660 bits/bin
    # 2 parameters, 42 syntax-tree nodes (chemoeq count)
    # equation (constants fitted on train): cei = G/(G + (C + G*(G + G))*0.006462092337439408 + 0.11031597263605514)


    def model(C, G, p):
        return G/(G + p[0]*(C + G*(G + G)) + p[1])

    return model(C, G, p)


def split_20(C, G):
    """Split 20: the PySR's final equation, its code as written, with the constants fitted on this split's training bins."""
    p = np.array([0.005106186828143913])

    # PySR retracked30_cei_x30 on split 20 (rows in /home/dver/Documents/chemoeqmaster/chemoeqprimitive/data_retracked30, bins weighted equal): best hall-of-fame program by val score
    # score 0.050061 (val gain 0.065361 minus penalty), train gain 0.084676 bits/bin
    # 1 parameters, 41 syntax-tree nodes (chemoeq count)
    # equation (constants fitted on train): cei = G/(C*0.005106186828143913 + G + G + exp(-C + G))


    def model(C, G, p):
        return G/(C*p[0] + 2*G + np.exp(-C + G))

    return model(C, G, p)


def split_21(C, G):
    """Split 21: the PySR's final equation, its code as written, with the constants fitted on this split's training bins."""
    p = np.array([-0.004745167846744598, -0.05151127798014277])

    # PySR retracked30_cei_x30 on split 21 (rows in /home/dver/Documents/chemoeqmaster/chemoeqprimitive/data_retracked30, bins weighted equal): best hall-of-fame program by val score
    # score 0.063920 (val gain 0.080420 minus penalty), train gain 0.069507 bits/bin
    # 2 parameters, 35 syntax-tree nodes (chemoeq count)
    # equation (constants fitted on train): cei = G/(-(-0.004745167846744598)*C + G + G - 1*(-0.05151127798014277))


    def model(C, G, p):
        return G/(-C*p[0] + 2*G - p[1])

    return model(C, G, p)


def split_22(C, G):
    """Split 22: the PySR's final equation, its code as written, with the constants fitted on this split's training bins."""
    p = np.array([-0.0061332148342048715, 26.24631950820557])

    # PySR retracked30_cei_x30 on split 22 (rows in /home/dver/Documents/chemoeqmaster/chemoeqprimitive/data_retracked30, bins weighted equal): best hall-of-fame program by val score
    # score 0.075302 (val gain 0.095102 minus penalty), train gain 0.082205 bits/bin
    # 2 parameters, 46 syntax-tree nodes (chemoeq count)
    # equation (constants fitted on train): cei = G/(G + (G - (C + G*(G + G)) - 1*26.24631950820557)*(-0.0061332148342048715))


    def model(C, G, p):
        return G/(G + p[0]*(G - p[1] - (C + G*(G + G))))

    return model(C, G, p)


def split_23(C, G):
    """Split 23: the PySR's final equation, its code as written, with the constants fitted on this split's training bins."""
    p = np.array([0.004820195518418555, 9.002459440582614])

    # PySR retracked30_cei_x30 on split 23 (rows in /home/dver/Documents/chemoeqmaster/chemoeqprimitive/data_retracked30, bins weighted equal): best hall-of-fame program by val score
    # score 0.070367 (val gain 0.086267 minus penalty), train gain 0.075267 bits/bin
    # 2 parameters, 33 syntax-tree nodes (chemoeq count)
    # equation (constants fitted on train): cei = G/(G + G + (C + 9.002459440582614)*0.004820195518418555)


    def model(C, G, p):
        return G/(2*G + p[0]*(C + p[1]))

    return model(C, G, p)


def split_24(C, G):
    """Split 24: the PySR's final equation, its code as written, with the constants fitted on this split's training bins."""
    p = np.array([-0.0037041533941340236, -13.101412976609355, 0.5263722062713062])

    # PySR retracked30_cei_x30 on split 24 (rows in /home/dver/Documents/chemoeqmaster/chemoeqprimitive/data_retracked30, bins weighted equal): best hall-of-fame program by val score
    # score 0.050562 (val gain 0.076962 minus penalty), train gain 0.082706 bits/bin
    # 3 parameters, 58 syntax-tree nodes (chemoeq count)
    # equation (constants fitted on train): cei = tanh(G/((-0.0037041533941340236)*(-(C + G*G) - 13.101412976609355)))*0.5263722062713062


    def model(C, G, p):
        return p[2]*np.tanh(G/(p[0]*(p[1] - (C + G*G))))

    return model(C, G, p)


def split_25(C, G):
    """Split 25: the PySR's final equation, its code as written, with the constants fitted on this split's training bins."""
    p = np.array([-0.0800262272746898, 0.005573644230424255])

    # PySR retracked30_cei_x30 on split 25 (rows in /home/dver/Documents/chemoeqmaster/chemoeqprimitive/data_retracked30, bins weighted equal): best hall-of-fame program by val score
    # score 0.065681 (val gain 0.085481 minus penalty), train gain 0.068865 bits/bin
    # 2 parameters, 46 syntax-tree nodes (chemoeq count)
    # equation (constants fitted on train): cei = G/(G + (C + (G + G)*(G + G))*0.005573644230424255 - 1*(-0.0800262272746898))


    def model(C, G, p):
        return G/(G - p[0] + p[1]*(C + (G + G)*(G + G)))

    return model(C, G, p)


def split_26(C, G):
    """Split 26: the PySR's final equation, its code as written, with the constants fitted on this split's training bins."""
    p = np.array([0.007151470090138096, 0.18883631712614674])

    # PySR retracked30_cei_x30 on split 26 (rows in /home/dver/Documents/chemoeqmaster/chemoeqprimitive/data_retracked30, bins weighted equal): best hall-of-fame program by val score
    # score 0.053778 (val gain 0.071178 minus penalty), train gain 0.083925 bits/bin
    # 2 parameters, 38 syntax-tree nodes (chemoeq count)
    # equation (constants fitted on train): cei = G/(G + (C + G*G)*0.007151470090138096 + 0.18883631712614674)


    def model(C, G, p):
        return G/(G + p[0]*(C + G*G) + p[1])

    return model(C, G, p)


def split_27(C, G):
    """Split 27: the PySR's final equation, its code as written, with the constants fitted on this split's training bins."""
    p = np.array([0.0031614854439832624, 0.04652201464971461, 2.950509912517332e-07])

    # PySR retracked30_cei_x30 on split 27 (rows in /home/dver/Documents/chemoeqmaster/chemoeqprimitive/data_retracked30, bins weighted equal): best hall-of-fame program by val score
    # score 0.073526 (val gain 0.095726 minus penalty), train gain 0.079237 bits/bin
    # 3 parameters, 44 syntax-tree nodes (chemoeq count)
    # equation (constants fitted on train): cei = G/(C*(C*2.950509912517332e-7 + 0.0031614854439832624) + G + G + 0.04652201464971461)


    def model(C, G, p):
        return G/(C*(C*p[2] + p[0]) + 2*G + p[1])

    return model(C, G, p)


def split_28(C, G):
    """Split 28: the PySR's final equation, its code as written, with the constants fitted on this split's training bins."""
    p = np.array([-0.03874873204976671, 0.004589873088092226])

    # PySR retracked30_cei_x30 on split 28 (rows in /home/dver/Documents/chemoeqmaster/chemoeqprimitive/data_retracked30, bins weighted equal): best hall-of-fame program by val score
    # score 0.060070 (val gain 0.075970 minus penalty), train gain 0.073451 bits/bin
    # 2 parameters, 33 syntax-tree nodes (chemoeq count)
    # equation (constants fitted on train): cei = G/(G - (-0.004589873088092226*C - G - 0.03874873204976671))


    def model(C, G, p):
        return G/(C*p[1] + 2*G - p[0])

    return model(C, G, p)


def split_29(C, G):
    """Split 29: the PySR's final equation, its code as written, with the constants fitted on this split's training bins."""
    p = np.array([0.005782702353350649, 0.1595444059540404])

    # PySR retracked30_cei_x30 on split 29 (rows in /home/dver/Documents/chemoeqmaster/chemoeqprimitive/data_retracked30, bins weighted equal): best hall-of-fame program by val score
    # score 0.097435 (val gain 0.116035 minus penalty), train gain 0.069235 bits/bin
    # 2 parameters, 42 syntax-tree nodes (chemoeq count)
    # equation (constants fitted on train): cei = G/(G + (C + G*(G + G))*0.005782702353350649 + 0.1595444059540404)


    def model(C, G, p):
        return G/(G + p[0]*(C + G*(G + G)) + p[1])

    return model(C, G, p)


MODELS = {0: split_0, 1: split_1, 2: split_2, 3: split_3, 4: split_4, 5: split_5, 6: split_6, 7: split_7, 8: split_8, 9: split_9, 10: split_10, 11: split_11, 12: split_12, 13: split_13, 14: split_14, 15: split_15, 16: split_16, 17: split_17, 18: split_18, 19: split_19, 20: split_20, 21: split_21, 22: split_22, 23: split_23, 24: split_24, 25: split_25, 26: split_26, 27: split_27, 28: split_28, 29: split_29}


def clip(cei):
    """As the search scored it."""
    return np.clip(cei, -0.995, 0.995)
```
