## Supplemental file 1 for "Understanding chemotaxis through AI-guided equation discovery from quantitative experimental data": S18_pysr_cei_complexity_penalty_x100.py

```
"""S18 Table as Python: PySR equations for CEI, complexity penalty ×100.

split_<r>(C, G) gives the predicted CEI of split r (30 splits: 0-29); C is the concentration in nM, G the
gradient in nM/um, both NumPy arrays (or numbers). Each function holds the program exactly as it was written,
called with its fitted constants p.
The search scored every prediction clipped to [-0.995, 0.995]; clip() below does the same.
"""
import math

import numpy as np


def split_0(C, G):
    """Split 0: the PySR's final equation, its code as written, with the constants fitted on this split's training bins."""
    p = np.array([0.0073147895854775566, 7.2437861398245085])

    # PySR retracked30_cei_x100 on split 0 (rows in /home/dver/Documents/chemoeqmaster/chemoeqprimitive/data_retracked30, bins weighted equal): best hall-of-fame program by val score
    # score 0.028759 (val gain 0.086759 minus penalty), train gain 0.075478 bits/bin
    # 2 parameters, 38 syntax-tree nodes (chemoeq count)
    # equation (constants fitted on train): cei = G/(G + (C + G*G + 7.2437861398245085)*0.0073147895854775566)


    def model(C, G, p):
        return G/(G + p[0]*(C + G*G + p[1]))

    return model(C, G, p)


def split_1(C, G):
    """Split 1: the PySR's final equation, its code as written, with the constants fitted on this split's training bins."""
    p = np.array([0.12594386591714496])

    # PySR retracked30_cei_x100 on split 1 (rows in /home/dver/Documents/chemoeqmaster/chemoeqprimitive/data_retracked30, bins weighted equal): best hall-of-fame program by val score
    # score 0.013119 (val gain 0.045119 minus penalty), train gain 0.053242 bits/bin
    # 1 parameters, 22 syntax-tree nodes (chemoeq count)
    # equation (constants fitted on train): cei = G/(G + G + G + G + G + 0.12594386591714496)


    def model(C, G, p):
        return G/(5*G + p[0])

    return model(C, G, p)


def split_2(C, G):
    """Split 2: the PySR's final equation, its code as written, with the constants fitted on this split's training bins."""
    p = np.array([0.004827711273594267, 0.04278525954172445])

    # PySR retracked30_cei_x100 on split 2 (rows in /home/dver/Documents/chemoeqmaster/chemoeqprimitive/data_retracked30, bins weighted equal): best hall-of-fame program by val score
    # score 0.009359 (val gain 0.062359 minus penalty), train gain 0.078126 bits/bin
    # 2 parameters, 33 syntax-tree nodes (chemoeq count)
    # equation (constants fitted on train): cei = G/(C*0.004827711273594267 + G + G + 0.04278525954172445)


    def model(C, G, p):
        return G/(C*p[0] + 2*G + p[1])

    return model(C, G, p)


def split_3(C, G):
    """Split 3: the PySR's final equation, its code as written, with the constants fitted on this split's training bins."""
    p = np.array([0.004881062868329205, 0.049036981587780554])

    # PySR retracked30_cei_x100 on split 3 (rows in /home/dver/Documents/chemoeqmaster/chemoeqprimitive/data_retracked30, bins weighted equal): best hall-of-fame program by val score
    # score 0.013502 (val gain 0.066502 minus penalty), train gain 0.070713 bits/bin
    # 2 parameters, 33 syntax-tree nodes (chemoeq count)
    # equation (constants fitted on train): cei = G/(C*0.004881062868329205 + G + G + 0.049036981587780554)


    def model(C, G, p):
        return G/(C*p[0] + 2*G + p[1])

    return model(C, G, p)


def split_4(C, G):
    """Split 4: the PySR's final equation, its code as written, with the constants fitted on this split's training bins."""
    p = np.array([-10.626161332590156, -236.43695106098258])

    # PySR retracked30_cei_x100 on split 4 (rows in /home/dver/Documents/chemoeqmaster/chemoeqprimitive/data_retracked30, bins weighted equal): best hall-of-fame program by val score
    # score 0.037003 (val gain 0.090003 minus penalty), train gain 0.075617 bits/bin
    # 2 parameters, 33 syntax-tree nodes (chemoeq count)
    # equation (constants fitted on train): cei = G/(G - (-G + (C - 1*(-10.626161332590156))/(-236.43695106098258)))


    def model(C, G, p):
        return G/(2*G - (C - p[0])/p[1])

    return model(C, G, p)


def split_5(C, G):
    """Split 5: the PySR's final equation, its code as written, with the constants fitted on this split's training bins."""
    p = np.array([-0.005405378838606129, -0.02899097678243308])

    # PySR retracked30_cei_x100 on split 5 (rows in /home/dver/Documents/chemoeqmaster/chemoeqprimitive/data_retracked30, bins weighted equal): best hall-of-fame program by val score
    # score 0.038998 (val gain 0.093998 minus penalty), train gain 0.061118 bits/bin
    # 2 parameters, 35 syntax-tree nodes (chemoeq count)
    # equation (constants fitted on train): cei = G/(G - (C*(-0.005405378838606129) - (G - 1*(-0.02899097678243308))))


    def model(C, G, p):
        return G/(-C*p[0] + 2*G - p[1])

    return model(C, G, p)


def split_6(C, G):
    """Split 6: the PySR's final equation, its code as written, with the constants fitted on this split's training bins."""
    p = np.array([-19.21282100154172, 137.60565504028142])

    # PySR retracked30_cei_x100 on split 6 (rows in /home/dver/Documents/chemoeqmaster/chemoeqprimitive/data_retracked30, bins weighted equal): best hall-of-fame program by val score
    # score 0.011472 (val gain 0.069472 minus penalty), train gain 0.090914 bits/bin
    # 2 parameters, 38 syntax-tree nodes (chemoeq count)
    # equation (constants fitted on train): cei = G/(G + (C + G*G - 1*(-19.21282100154172))/137.60565504028142)


    def model(C, G, p):
        return G/(G + (C + G*G - p[0])/p[1])

    return model(C, G, p)


def split_7(C, G):
    """Split 7: the PySR's final equation, its code as written, with the constants fitted on this split's training bins."""
    p = np.array([-0.01102877835862866, 3.3899055836929444])

    # PySR retracked30_cei_x100 on split 7 (rows in /home/dver/Documents/chemoeqmaster/chemoeqprimitive/data_retracked30, bins weighted equal): best hall-of-fame program by val score
    # score 0.035941 (val gain 0.085941 minus penalty), train gain 0.057960 bits/bin
    # 2 parameters, 30 syntax-tree nodes (chemoeq count)
    # equation (constants fitted on train): cei = G/(G - (-0.01102877835862866)*(C + 3.3899055836929444))


    def model(C, G, p):
        return G/(G - p[0]*(C + p[1]))

    return model(C, G, p)


def split_8(C, G):
    """Split 8: the PySR's final equation, its code as written, with the constants fitted on this split's training bins."""
    p = np.array([-0.057020554512982026, 0.0047084357125607565])

    # PySR retracked30_cei_x100 on split 8 (rows in /home/dver/Documents/chemoeqmaster/chemoeqprimitive/data_retracked30, bins weighted equal): best hall-of-fame program by val score
    # score 0.046871 (val gain 0.099871 minus penalty), train gain 0.068105 bits/bin
    # 2 parameters, 33 syntax-tree nodes (chemoeq count)
    # equation (constants fitted on train): cei = G/(C*0.0047084357125607565 + G + G - 1*(-0.057020554512982026))


    def model(C, G, p):
        return G/(C*p[1] + 2*G - p[0])

    return model(C, G, p)


def split_9(C, G):
    """Split 9: the PySR's final equation, its code as written, with the constants fitted on this split's training bins."""
    p = np.array([0.004632180755106272, 0.03842531305789712])

    # PySR retracked30_cei_x100 on split 9 (rows in /home/dver/Documents/chemoeqmaster/chemoeqprimitive/data_retracked30, bins weighted equal): best hall-of-fame program by val score
    # score 0.018552 (val gain 0.071552 minus penalty), train gain 0.081071 bits/bin
    # 2 parameters, 33 syntax-tree nodes (chemoeq count)
    # equation (constants fitted on train): cei = G/(C*0.004632180755106272 + G + G + 0.03842531305789712)


    def model(C, G, p):
        return G/(C*p[0] + 2*G + p[1])

    return model(C, G, p)


def split_10(C, G):
    """Split 10: the PySR's final equation, its code as written, with the constants fitted on this split's training bins."""
    p = np.array([-0.004536863837640999, -0.05706392408010196])

    # PySR retracked30_cei_x100 on split 10 (rows in /home/dver/Documents/chemoeqmaster/chemoeqprimitive/data_retracked30, bins weighted equal): best hall-of-fame program by val score
    # score 0.015711 (val gain 0.070711 minus penalty), train gain 0.074064 bits/bin
    # 2 parameters, 35 syntax-tree nodes (chemoeq count)
    # equation (constants fitted on train): cei = G/(-(-0.004536863837640999)*C + G + G - 1*(-0.05706392408010196))


    def model(C, G, p):
        return G/(-C*p[0] + 2*G - p[1])

    return model(C, G, p)


def split_11(C, G):
    """Split 11: the PySR's final equation, its code as written, with the constants fitted on this split's training bins."""
    p = np.array([-0.536010693859339, 0.00407023454582502])

    # PySR retracked30_cei_x100 on split 11 (rows in /home/dver/Documents/chemoeqmaster/chemoeqprimitive/data_retracked30, bins weighted equal): best hall-of-fame program by val score
    # score 0.014076 (val gain 0.067076 minus penalty), train gain 0.064416 bits/bin
    # 2 parameters, 33 syntax-tree nodes (chemoeq count)
    # equation (constants fitted on train): cei = G/(G - (-0.00407023454582502*C - G - 0.536010693859339))


    def model(C, G, p):
        return G/(C*p[1] + 2*G - p[0])

    return model(C, G, p)


def split_12(C, G):
    """Split 12: the PySR's final equation, its code as written, with the constants fitted on this split's training bins."""
    p = np.array([0.0005122385642354101])

    # PySR retracked30_cei_x100 on split 12 (rows in /home/dver/Documents/chemoeqmaster/chemoeqprimitive/data_retracked30, bins weighted equal): best hall-of-fame program by val score
    # score 0.032153 (val gain 0.073153 minus penalty), train gain 0.061632 bits/bin
    # 1 parameters, 31 syntax-tree nodes (chemoeq count)
    # equation (constants fitted on train): cei = G/(G + G + exp(C*0.0005122385642354101))


    def model(C, G, p):
        return G/(2*G + np.exp(C*p[0]))

    return model(C, G, p)


def split_13(C, G):
    """Split 13: the PySR's final equation, its code as written, with the constants fitted on this split's training bins."""
    p = np.array([0.009483760637191464, 0.08299438830145751])

    # PySR retracked30_cei_x100 on split 13 (rows in /home/dver/Documents/chemoeqmaster/chemoeqprimitive/data_retracked30, bins weighted equal): best hall-of-fame program by val score
    # score 0.013524 (val gain 0.063524 minus penalty), train gain 0.076584 bits/bin
    # 2 parameters, 30 syntax-tree nodes (chemoeq count)
    # equation (constants fitted on train): cei = G/(C*0.009483760637191464 + G + 0.08299438830145751)


    def model(C, G, p):
        return G/(C*p[0] + G + p[1])

    return model(C, G, p)


def split_14(C, G):
    """Split 14: the PySR's final equation, its code as written, with the constants fitted on this split's training bins."""
    p = np.array([-9.078635084289601, 181.7319652001221])

    # PySR retracked30_cei_x100 on split 14 (rows in /home/dver/Documents/chemoeqmaster/chemoeqprimitive/data_retracked30, bins weighted equal): best hall-of-fame program by val score
    # score 0.034036 (val gain 0.089036 minus penalty), train gain 0.076450 bits/bin
    # 2 parameters, 35 syntax-tree nodes (chemoeq count)
    # equation (constants fitted on train): cei = G/(G - (-G + (-C - 9.078635084289601)/181.7319652001221))


    def model(C, G, p):
        return G/(2*G - (-C + p[0])/p[1])

    return model(C, G, p)


def split_15(C, G):
    """Split 15: the PySR's final equation, its code as written, with the constants fitted on this split's training bins."""
    p = np.array([-0.09323265050945073])

    # PySR retracked30_cei_x100 on split 15 (rows in /home/dver/Documents/chemoeqmaster/chemoeqprimitive/data_retracked30, bins weighted equal): best hall-of-fame program by val score
    # score 0.020295 (val gain 0.052295 minus penalty), train gain 0.051230 bits/bin
    # 1 parameters, 22 syntax-tree nodes (chemoeq count)
    # equation (constants fitted on train): cei = G/(G + G + G + G + G - 1*(-0.09323265050945073))


    def model(C, G, p):
        return G/(5*G - p[0])

    return model(C, G, p)


def split_16(C, G):
    """Split 16: the PySR's final equation, its code as written, with the constants fitted on this split's training bins."""
    p = np.array([-0.14513215963296616])

    # PySR retracked30_cei_x100 on split 16 (rows in /home/dver/Documents/chemoeqmaster/chemoeqprimitive/data_retracked30, bins weighted equal): best hall-of-fame program by val score
    # score 0.017364 (val gain 0.049364 minus penalty), train gain 0.049760 bits/bin
    # 1 parameters, 22 syntax-tree nodes (chemoeq count)
    # equation (constants fitted on train): cei = G/(G - (-(G + G + G + G) - 0.14513215963296616))


    def model(C, G, p):
        return G/(5*G - p[0])

    return model(C, G, p)


def split_17(C, G):
    """Split 17: the PySR's final equation, its code as written, with the constants fitted on this split's training bins."""
    p = np.array([0.0048424132879905804, 0.04547464289371374])

    # PySR retracked30_cei_x100 on split 17 (rows in /home/dver/Documents/chemoeqmaster/chemoeqprimitive/data_retracked30, bins weighted equal): best hall-of-fame program by val score
    # score 0.033005 (val gain 0.086005 minus penalty), train gain 0.070868 bits/bin
    # 2 parameters, 33 syntax-tree nodes (chemoeq count)
    # equation (constants fitted on train): cei = G/(C*0.0048424132879905804 + G + G + 0.04547464289371374)


    def model(C, G, p):
        return G/(C*p[0] + 2*G + p[1])

    return model(C, G, p)


def split_18(C, G):
    """Split 18: the PySR's final equation, its code as written, with the constants fitted on this split's training bins."""
    p = np.array([0.09570835413590134])

    # PySR retracked30_cei_x100 on split 18 (rows in /home/dver/Documents/chemoeqmaster/chemoeqprimitive/data_retracked30, bins weighted equal): best hall-of-fame program by val score
    # score 0.007806 (val gain 0.039806 minus penalty), train gain 0.054860 bits/bin
    # 1 parameters, 22 syntax-tree nodes (chemoeq count)
    # equation (constants fitted on train): cei = G/(G + G + G + G + G + 0.09570835413590134)


    def model(C, G, p):
        return G/(5*G + p[0])

    return model(C, G, p)


def split_19(C, G):
    """Split 19: the PySR's final equation, its code as written, with the constants fitted on this split's training bins."""
    p = np.array([0.004873310654347033, 0.03185690215404339])

    # PySR retracked30_cei_x100 on split 19 (rows in /home/dver/Documents/chemoeqmaster/chemoeqprimitive/data_retracked30, bins weighted equal): best hall-of-fame program by val score
    # score 0.041092 (val gain 0.094092 minus penalty), train gain 0.063564 bits/bin
    # 2 parameters, 33 syntax-tree nodes (chemoeq count)
    # equation (constants fitted on train): cei = G/(C*0.004873310654347033 + G + G + 0.03185690215404339)


    def model(C, G, p):
        return G/(C*p[0] + 2*G + p[1])

    return model(C, G, p)


def split_20(C, G):
    """Split 20: the PySR's final equation, its code as written, with the constants fitted on this split's training bins."""
    p = np.array([-0.07977461792800243])

    # PySR retracked30_cei_x100 on split 20 (rows in /home/dver/Documents/chemoeqmaster/chemoeqprimitive/data_retracked30, bins weighted equal): best hall-of-fame program by val score
    # score 0.013221 (val gain 0.045221 minus penalty), train gain 0.051976 bits/bin
    # 1 parameters, 22 syntax-tree nodes (chemoeq count)
    # equation (constants fitted on train): cei = G/(G + G + G - (-(G + G) - 0.07977461792800243))


    def model(C, G, p):
        return G/(5*G - p[0])

    return model(C, G, p)


def split_21(C, G):
    """Split 21: the PySR's final equation, its code as written, with the constants fitted on this split's training bins."""
    p = np.array([0.006229901193670768, 17.4327143050422])

    # PySR retracked30_cei_x100 on split 21 (rows in /home/dver/Documents/chemoeqmaster/chemoeqprimitive/data_retracked30, bins weighted equal): best hall-of-fame program by val score
    # score 0.025739 (val gain 0.078739 minus penalty), train gain 0.067766 bits/bin
    # 2 parameters, 33 syntax-tree nodes (chemoeq count)
    # equation (constants fitted on train): cei = G/(G + G + (C + 17.4327143050422)*0.006229901193670768)


    def model(C, G, p):
        return G/(2*G + p[0]*(C + p[1]))

    return model(C, G, p)


def split_22(C, G):
    """Split 22: the PySR's final equation, its code as written, with the constants fitted on this split's training bins."""
    p = np.array([0.0046882746518962445, 0.03736652357665958])

    # PySR retracked30_cei_x100 on split 22 (rows in /home/dver/Documents/chemoeqmaster/chemoeqprimitive/data_retracked30, bins weighted equal): best hall-of-fame program by val score
    # score 0.036098 (val gain 0.089098 minus penalty), train gain 0.076805 bits/bin
    # 2 parameters, 33 syntax-tree nodes (chemoeq count)
    # equation (constants fitted on train): cei = G/(C*0.0046882746518962445 + G + G + 0.03736652357665958)


    def model(C, G, p):
        return G/(C*p[0] + 2*G + p[1])

    return model(C, G, p)


def split_23(C, G):
    """Split 23: the PySR's final equation, its code as written, with the constants fitted on this split's training bins."""
    p = np.array([0.004820621852373323, 0.04332744924406022])

    # PySR retracked30_cei_x100 on split 23 (rows in /home/dver/Documents/chemoeqmaster/chemoeqprimitive/data_retracked30, bins weighted equal): best hall-of-fame program by val score
    # score 0.033267 (val gain 0.086267 minus penalty), train gain 0.075267 bits/bin
    # 2 parameters, 33 syntax-tree nodes (chemoeq count)
    # equation (constants fitted on train): cei = G/(C*0.004820621852373323 + G + G + 0.04332744924406022)


    def model(C, G, p):
        return G/(C*p[0] + 2*G + p[1])

    return model(C, G, p)


def split_24(C, G):
    """Split 24: the PySR's final equation, its code as written, with the constants fitted on this split's training bins."""
    p = np.array([0.0047245147276502916, 0.03463229267662885])

    # PySR retracked30_cei_x100 on split 24 (rows in /home/dver/Documents/chemoeqmaster/chemoeqprimitive/data_retracked30, bins weighted equal): best hall-of-fame program by val score
    # score 0.014329 (val gain 0.067329 minus penalty), train gain 0.076386 bits/bin
    # 2 parameters, 33 syntax-tree nodes (chemoeq count)
    # equation (constants fitted on train): cei = G/(C*0.004724514727650292 + G + G + 0.03463229267662885)


    def model(C, G, p):
        return G/(C*p[0] + 2*G + p[1])

    return model(C, G, p)


def split_25(C, G):
    """Split 25: the PySR's final equation, its code as written, with the constants fitted on this split's training bins."""
    p = np.array([-10.48476139420938, 0.0064260721035446725])

    # PySR retracked30_cei_x100 on split 25 (rows in /home/dver/Documents/chemoeqmaster/chemoeqprimitive/data_retracked30, bins weighted equal): best hall-of-fame program by val score
    # score 0.021449 (val gain 0.081449 minus penalty), train gain 0.067468 bits/bin
    # 2 parameters, 40 syntax-tree nodes (chemoeq count)
    # equation (constants fitted on train): cei = G/(G - 0.006426072103544673*(-C - G*G - 10.48476139420938))


    def model(C, G, p):
        return G/(G - p[1]*(-C - G*G + p[0]))

    return model(C, G, p)


def split_26(C, G):
    """Split 26: the PySR's final equation, its code as written, with the constants fitted on this split's training bins."""
    p = np.array([-0.004911448659644338, -0.2222356290938775])

    # PySR retracked30_cei_x100 on split 26 (rows in /home/dver/Documents/chemoeqmaster/chemoeqprimitive/data_retracked30, bins weighted equal): best hall-of-fame program by val score
    # score 0.007023 (val gain 0.062023 minus penalty), train gain 0.081094 bits/bin
    # 2 parameters, 35 syntax-tree nodes (chemoeq count)
    # equation (constants fitted on train): cei = G/(G + G - (C*(-0.004911448659644338) - 0.2222356290938775))


    def model(C, G, p):
        return G/(-C*p[0] + 2*G - p[1])

    return model(C, G, p)


def split_27(C, G):
    """Split 27: the PySR's final equation, its code as written, with the constants fitted on this split's training bins."""
    p = np.array([0.0005715938796617431])

    # PySR retracked30_cei_x100 on split 27 (rows in /home/dver/Documents/chemoeqmaster/chemoeqprimitive/data_retracked30, bins weighted equal): best hall-of-fame program by val score
    # score 0.044018 (val gain 0.085018 minus penalty), train gain 0.063029 bits/bin
    # 1 parameters, 31 syntax-tree nodes (chemoeq count)
    # equation (constants fitted on train): cei = G/(G + G + exp(C*0.0005715938796617431))


    def model(C, G, p):
        return G/(2*G + np.exp(C*p[0]))

    return model(C, G, p)


def split_28(C, G):
    """Split 28: the PySR's final equation, its code as written, with the constants fitted on this split's training bins."""
    p = np.array([-0.004589871900527151, -0.03874870497165572])

    # PySR retracked30_cei_x100 on split 28 (rows in /home/dver/Documents/chemoeqmaster/chemoeqprimitive/data_retracked30, bins weighted equal): best hall-of-fame program by val score
    # score 0.020970 (val gain 0.075970 minus penalty), train gain 0.073451 bits/bin
    # 2 parameters, 35 syntax-tree nodes (chemoeq count)
    # equation (constants fitted on train): cei = G/(G - (C*(-0.004589871900527151) - G - 0.03874870497165572))


    def model(C, G, p):
        return G/(-C*p[0] + 2*G - p[1])

    return model(C, G, p)


def split_29(C, G):
    """Split 29: the PySR's final equation, its code as written, with the constants fitted on this split's training bins."""
    p = np.array([-0.004833427495590681, -0.04740756463502404])

    # PySR retracked30_cei_x100 on split 29 (rows in /home/dver/Documents/chemoeqmaster/chemoeqprimitive/data_retracked30, bins weighted equal): best hall-of-fame program by val score
    # score 0.056400 (val gain 0.111400 minus penalty), train gain 0.063267 bits/bin
    # 2 parameters, 35 syntax-tree nodes (chemoeq count)
    # equation (constants fitted on train): cei = G/(G - (C*(-0.004833427495590681) - G) - 1*(-0.04740756463502404))


    def model(C, G, p):
        return G/(-C*p[0] + 2*G - p[1])

    return model(C, G, p)


MODELS = {0: split_0, 1: split_1, 2: split_2, 3: split_3, 4: split_4, 5: split_5, 6: split_6, 7: split_7, 8: split_8, 9: split_9, 10: split_10, 11: split_11, 12: split_12, 13: split_13, 14: split_14, 15: split_15, 16: split_16, 17: split_17, 18: split_18, 19: split_19, 20: split_20, 21: split_21, 22: split_22, 23: split_23, 24: split_24, 25: split_25, 26: split_26, 27: split_27, 28: split_28, 29: split_29}


def clip(cei):
    """As the search scored it."""
    return np.clip(cei, -0.995, 0.995)
```
