## Supplemental file 1 for "Understanding chemotaxis through AI-guided equation discovery from quantitative experimental data": S19_llm_speed_complexity_penalty_x0_01.py

````
"""S19 Table as Python: LLM equations for speed, complexity penalty ×0.01.

split_<r>(C, G) gives the predicted speed (µm/min) of split r (30 splits: 0-29); C is the concentration in nM, G the
gradient in nM/um, both NumPy arrays (or numbers). Each function holds the program exactly as it was written,
called with its fitted constants p.

Above each split_<r>() is the LLM's raw reply that proposed it, as a comment; RAW_REPLIES at the end
holds the same replies as strings (None for a seed program).
"""
import math

import numpy as np


# Split 0: the LLM's raw reply (iteration 25, prompt 3, 342 tokens, finish: stop); the equation below is its code block.
#   The data shows speed increases with concentration up to ~50 nM, then decreases at high C (e.g., 1e6 nM), while gradients generally reduce speed more strongly at low/medium C but have a complex interaction at high C. I'll use a log-normal bell curve for the concentration dependence (sharper decay at high C) and a saturating negative gradient term that is modulated by concentration to capture the reduced gradient effect at very high C.
#
#   ```python
#   N_PARAMS = 7
#   PARAM_INIT = [12.0, 8.0, 3.5, 1.5, 8.0, -4.0, 50.0]
#
#   def model(C, G, p):
#       v0, A, mu, s_l, s_r, B_g, K_mod = p
#       c = np.maximum(C, 1e-9)
#       x = np.log(c)
#       # Asymmetric Gaussian in log-space: sharper decay at high C
#       s = np.where(x <= mu, s_l, s_r)
#       bell = A * np.exp(-np.square(x - mu) / (2.0 * s ** 2))
#       # Gradient effect: saturating, modulated by concentration (less effect at high C)
#       g = np.maximum(G, 1e-9)
#       grad = B_g * g / (g + K_mod) / (1.0 + c / 1000.0)
#       return np.maximum(v0 + bell + grad, 7.5)
#   ```
def split_0(C, G):
    """Split 0: the LLM's final equation, its code as written, with the constants fitted on this split's training bins."""
    p = np.array([12.065420530118757, 7.091462029131442, 3.5220179299762098, 1.098706528047674, 5.461280311058616, -4.6063528386999675, 0.8130390884279954])

    def model(C, G, p):
        v0, A, mu, s_l, s_r, B_g, K_mod = p
        c = np.maximum(C, 1e-9)
        x = np.log(c)
        # Asymmetric Gaussian in log-space: sharper decay at high C
        s = np.where(x <= mu, s_l, s_r)
        bell = A * np.exp(-np.square(x - mu) / (2.0 * s ** 2))
        # Gradient effect: saturating, modulated by concentration (less effect at high C)
        g = np.maximum(G, 1e-9)
        grad = B_g * g / (g + K_mod) / (1.0 + c / 1000.0)
        return np.maximum(v0 + bell + grad, 7.5)

    return model(C, G, p)


# Split 1: the LLM's raw reply (iteration 16, prompt 4, 291 tokens, finish: stop); the equation below is its code block.
#   A mechanistic "receptor occupancy + gradient bias" model: speed = baseline * (1 + saturating activation) - desensitization penalty, plus a gradient-driven directional bias that scales with the unbound receptor fraction (so high C desensitizes the gradient response), using only exp/log and arithmetic.
#
#   ```python
#   import numpy as np
#
#   N_PARAMS = 5
#   PARAM_INIT = [12.0, 8.0, 10.0, 3.0, 0.02]
#
#   def model(C, G, p):
#       v0, A_act, K_act, A_des, k_g = p
#       C_pos = np.maximum(C, 0.0)
#       G_pos = np.maximum(G, 0.0)
#
#       # Saturating activation (Michaelis-Menten)
#       act = A_act * C_pos / (K_act + C_pos)
#
#       # Logarithmic desensitization at high concentrations
#       inh = A_des * np.log1p(C_pos / 100.0)
#
#       # Gradient bias: proportional to free receptors (inverse of saturation)
#       grad_boost = k_g * G_pos * K_act / (K_act + C_pos)
#
#       return np.maximum(v0 + act - inh + grad_boost, 7.6)
#   ```
def split_1(C, G):
    """Split 1: the LLM's final equation, its code as written, with the constants fitted on this split's training bins."""
    p = np.array([11.803861541456218, 7.042930966754325, 5.326034070036053, 0.5913338421616479, -23.390081106014705])

    def model(C, G, p):
        v0, A_act, K_act, A_des, k_g = p
        C_pos = np.maximum(C, 0.0)
        G_pos = np.maximum(G, 0.0)
    
        # Saturating activation (Michaelis-Menten)
        act = A_act * C_pos / (K_act + C_pos)
    
        # Logarithmic desensitization at high concentrations
        inh = A_des * np.log1p(C_pos / 100.0)
    
        # Gradient bias: proportional to free receptors (inverse of saturation)
        grad_boost = k_g * G_pos * K_act / (K_act + C_pos)
    
        return np.maximum(v0 + act - inh + grad_boost, 7.6)

    return model(C, G, p)


# Split 2: the LLM's raw reply (iteration 24, prompt 5, 368 tokens, finish: stop); the equation below is its code block.
#   The data shows a biphasic concentration response (activation then inhibition) and a gradient effect that is negligible at low C, negative (slowing) at intermediate C, and vanishing at very high C. I model this with a Hill-activation term, a Hill-inhibition term, and a gradient term gated by the product of activation and the slope of the inhibition curve (representing receptor desensitization dynamics).
#
#   ```python
#   N_PARAMS = 7
#   PARAM_INIT = [12.0, 8.0, 50.0, -4.0, 1000.0, -3.0, 100.0]
#
#   def model(C, G, p):
#       v0, a_act, k_act, a_inh, k_inh, a_g, k_g = p
#       c = np.maximum(C, 1e-6)
#
#       # Biphasic concentration effect: Michaelis-Menten activation and inhibition
#       act = a_act * c / (c + k_act)
#       inh = a_inh * c / (c + k_inh)
#
#       # Gradient effect: saturating in G, scaled by sensitivity to change in inhibition
#       # Sensitivity is highest where d(inh)/dC is large, i.e., around C ~ k_inh
#       # Gate approximates the "window" of maximal chemotactic response
#       gate = (k_inh / (k_inh + c)) * (c / (c + k_act))
#
#       g_term = a_g * G / (G + k_g) * gate
#
#       return np.maximum(v0 + act + inh + g_term, 7.51)
#   ```
def split_2(C, G):
    """Split 2: the LLM's final equation, its code as written, with the constants fitted on this split's training bins."""
    p = np.array([11.727346876566868, -6.461796529359274, 2877.8477553359103, 9.33833241007947, 11.777969912683965, -899.9421391333998, 0.09860272874390186])

    def model(C, G, p):
        v0, a_act, k_act, a_inh, k_inh, a_g, k_g = p
        c = np.maximum(C, 1e-6)
    
        # Biphasic concentration effect: Michaelis-Menten activation and inhibition
        act = a_act * c / (c + k_act)
        inh = a_inh * c / (c + k_inh)
    
        # Gradient effect: saturating in G, scaled by sensitivity to change in inhibition
        # Sensitivity is highest where d(inh)/dC is large, i.e., around C ~ k_inh
        # Gate approximates the "window" of maximal chemotactic response
        gate = (k_inh / (k_inh + c)) * (c / (c + k_act))
    
        g_term = a_g * G / (G + k_g) * gate
    
        return np.maximum(v0 + act + inh + g_term, 7.51)

    return model(C, G, p)


# Split 3: the LLM's raw reply (iteration 25, prompt 2, 241 tokens, finish: stop); the equation below is its code block.
#   The data shows a baseline speed that rises with concentration (log-Gaussian) and a gradient response that is strongly suppressed at high concentrations; I model this as an additive log-Gaussian baseline plus a saturating gradient term multiplied by a Hill-function desensitization factor.
#
#   ```python
#   import numpy as np
#
#   N_PARAMS = 7
#   PARAM_INIT = [12.0, 8.0, 6.0, 4.0, 5.0, 3.0, 1000.0]
#
#   def model(C, G, p):
#       v0, amp, mu, sig, g_max, k_g, c_h = p
#       lc = np.log(np.maximum(C, 1e-9))
#       conc = amp * np.exp(-((lc - mu) / sig) ** 2)
#       grad_sat = g_max * G / (G + k_g)
#       sens = 1.0 / (1.0 + (C / c_h) ** 2)
#       return np.maximum(v0 + conc + grad_sat * sens, 7.5)
#   ```
def split_3(C, G):
    """Split 3: the LLM's final equation, its code as written, with the constants fitted on this split's training bins."""
    p = np.array([12.701266081151072, 7.104199514533783, 5.9238812940654935, 4.581268958212366, -2.8277570628751456, 0.0939322351145247, 8045.887074978911])

    def model(C, G, p):
        v0, amp, mu, sig, g_max, k_g, c_h = p
        lc = np.log(np.maximum(C, 1e-9))
        conc = amp * np.exp(-((lc - mu) / sig) ** 2)
        grad_sat = g_max * G / (G + k_g)
        sens = 1.0 / (1.0 + (C / c_h) ** 2)
        return np.maximum(v0 + conc + grad_sat * sens, 7.5)

    return model(C, G, p)


# Split 4: the LLM's raw reply (iteration 18, prompt 4, 266 tokens, finish: stop); the equation below is its code block.
#   The data shows speed increases with low concentration (activation), peaks, then decreases at high concentrations (inhibition), while the gradient contribution is small and saturates; I model this as a Hill activation term multiplied by a log-concentration Gaussian decay (to capture the broad peak and high-C drop) plus a saturating gradient term.
#
#   ```python
#   N_PARAMS = 7
#   PARAM_INIT = [12.0, 5.0, 15.0, 1.0, 2.0, 3.0, 1.0]
#
#   def model(C, G, p):
#       c = np.maximum(C, 1e-8)
#       g = np.maximum(G, 0.0)
#       lc = np.log(c)
#       hill = c**p[3] / (p[2]**p[3] + c**p[3])
#       conc = p[0] + p[1] * hill * np.exp(-((lc - p[4])**2) / (2.0 * p[5]**2))
#       grad = p[6] * g / (g + 100.0)
#       return np.maximum(conc + grad, 7.5)
#   ```
def split_4(C, G):
    """Split 4: the LLM's final equation, its code as written, with the constants fitted on this split's training bins."""
    p = np.array([11.940649737266035, 142.8384195565568, 12.489232025795417, 1.3629828995153646, -53.412874187526384, 23.47026704255788, -1.9378256988477491])

    def model(C, G, p):
        c = np.maximum(C, 1e-8)
        g = np.maximum(G, 0.0)
        lc = np.log(c)
        hill = c**p[3] / (p[2]**p[3] + c**p[3])
        conc = p[0] + p[1] * hill * np.exp(-((lc - p[4])**2) / (2.0 * p[5]**2))
        grad = p[6] * g / (g + 100.0)
        return np.maximum(conc + grad, 7.5)

    return model(C, G, p)


# Split 5: the LLM's raw reply (iteration 23, prompt 1, 353 tokens, finish: stop); the equation below is its code block.
#   The data show a non-monotonic base speed (peak ~50 nM, dip at high C) and a gradient response that saturates in G but is modulated by the local concentration regime. I use a log-normal base profile plus a second smaller peak to capture the high-C rebound, and scale the saturating gradient term by the total activity to reflect chemosensitivity changes.
#
#   ```python
#   import numpy as np
#
#   N_PARAMS = 8
#   PARAM_INIT = [12.0, 6.0, 3.9, 1.5, 4.0, 7.0, 2.0, 5.0]
#
#   def model(C, G, p):
#       v0, a1, m1, s1, a2, m2, s2, kg = p
#       cs = np.maximum(C, 1e-9)
#       lc = np.log(cs)
#
#       # Base speed: main peak at low-mid C + secondary peak at high C
#       g1 = np.exp(-0.5 * ((lc - m1) / s1) ** 2)
#       g2 = np.exp(-0.5 * ((lc - m2) / s2) ** 2)
#       base = v0 + a1 * g1 + a2 * g2
#
#       # Gradient response: saturates with G, scaled by activity (g1+g2)
#       act = g1 + g2
#       grad = kg * act * (G / (G + 10.0))
#
#       return np.maximum(base + grad, 7.5)
#   ```
def split_5(C, G):
    """Split 5: the LLM's final equation, its code as written, with the constants fitted on this split's training bins."""
    p = np.array([11.96816702313727, 6.654786832072471, 4.934643827471859, 2.3118043504086927, 4.591577397574847, 10.81090721261978, 1.9475929853737686, -2.3013287013402657])

    def model(C, G, p):
        v0, a1, m1, s1, a2, m2, s2, kg = p
        cs = np.maximum(C, 1e-9)
        lc = np.log(cs)
    
        # Base speed: main peak at low-mid C + secondary peak at high C
        g1 = np.exp(-0.5 * ((lc - m1) / s1) ** 2)
        g2 = np.exp(-0.5 * ((lc - m2) / s2) ** 2)
        base = v0 + a1 * g1 + a2 * g2
    
        # Gradient response: saturates with G, scaled by activity (g1+g2)
        act = g1 + g2
        grad = kg * act * (G / (G + 10.0))
    
        return np.maximum(base + grad, 7.5)

    return model(C, G, p)


# Split 6: the LLM's raw reply (iteration 27, prompt 7, 242 tokens, finish: stop); the equation below is its code block.
#   Idea: Model speed as a base motility plus a saturating activation by concentration, minus a saturating inhibition at high C (explaining the peak around 50–500 nM and drop at 1e6), multiplied by a linear gradient enhancement that is clamped to prevent negative speeds.
#
#   ```python
#   import numpy as np
#
#   N_PARAMS = 7
#   PARAM_INIT = [12.0, 8.0, 50.0, 0.3, 5000.0, 0.2, 0.05]
#
#   def model(C, G, p):
#       c = np.maximum(C, 1e-9)
#       act = c / (c + p[2])
#       inh = c**p[3] / (c**p[3] + p[4]**p[3])
#       grad = 1.0 + p[5] * G / (G + p[6])
#       return np.maximum((p[0] + p[1] * (act - inh)) * grad, 7.51)
#   ```
def split_6(C, G):
    """Split 6: the LLM's final equation, its code as written, with the constants fitted on this split's training bins."""
    p = np.array([11.582728852668819, 9.971075063783122, 7.535811335426612, 0.25478598934875024, 3936.1161009185807, -0.01888831232710225, -0.06078844683554912])

    def model(C, G, p):
        c = np.maximum(C, 1e-9)
        act = c / (c + p[2])
        inh = c**p[3] / (c**p[3] + p[4]**p[3])
        grad = 1.0 + p[5] * G / (G + p[6])
        return np.maximum((p[0] + p[1] * (act - inh)) * grad, 7.51)

    return model(C, G, p)


# Split 7: the LLM's raw reply (iteration 10, prompt 4, 390 tokens, finish: stop); the equation below is its code block.
#   The data show a non-monotonic speed vs. concentration (peaking ~50-100 nM, then declining at high C) and a weak, saturating gradient response that is largely independent of the concentration-induced slowdown. I model this as a baseline speed plus a Hill-function activation (to capture the sharp rise and subsequent decline via a ratio or subtractive inhibition) minus a log-concentration inhibition term, plus a simple saturating gradient term. To improve generalization over previous models, I use a more flexible "bell-curve" shape for the concentration effect by combining a saturating activation with a logarithmic inhibition, which better fits the drop-off at very high concentrations seen in the table (e.g., 1e6 nM drops to ~13.8).
#
#   ```python
#   N_PARAMS = 5
#   PARAM_INIT = [12.0, 10.0, 50.0, 0.5, 5.0]
#
#   def model(C, G, p):
#       v0, A, K, B, gK = p
#       c_safe = np.maximum(C, 1e-9)
#       # Activation: Michaelis-Menten
#       act = c_safe / (c_safe + np.maximum(K, 1e-9))
#       # Inhibition: Logarithmic suppression at high concentrations
#       inh = np.log1p(c_safe / np.maximum(K, 1e-9))
#       # Gradient: Saturating response
#       grad = gK * np.abs(G) / (np.abs(G) + np.maximum(gK, 1e-9))
#       # Combine: Baseline + Activated Speed - Inhibited Speed + Gradient
#       speed = v0 + A * act - B * inh + grad
#       return np.maximum(speed, 7.5)
#   ```
def split_7(C, G):
    """Split 7: the LLM's final equation, its code as written, with the constants fitted on this split's training bins."""
    p = np.array([11.924158989116933, 9.545110375574161, 7.686411086433711, 0.6473477604060451, -1.1353500010790152])

    def model(C, G, p):
        v0, A, K, B, gK = p
        c_safe = np.maximum(C, 1e-9)
        # Activation: Michaelis-Menten
        act = c_safe / (c_safe + np.maximum(K, 1e-9))
        # Inhibition: Logarithmic suppression at high concentrations
        inh = np.log1p(c_safe / np.maximum(K, 1e-9))
        # Gradient: Saturating response
        grad = gK * np.abs(G) / (np.abs(G) + np.maximum(gK, 1e-9))
        # Combine: Baseline + Activated Speed - Inhibited Speed + Gradient
        speed = v0 + A * act - B * inh + grad
        return np.maximum(speed, 7.5)

    return model(C, G, p)


# Split 8: the LLM's raw reply (iteration 27, prompt 7, 236 tokens, finish: stop); the equation below is its code block.
#   The data shows speed peaks at intermediate concentrations (~50 nM) and declines at high C, while the gradient boost saturates with concentration (inhibition of chemotaxis by high absolute cAMP); I model this as a basal speed plus a bell-shaped activation term (C/K)^a/(1+(C/K)^b) plus a saturating gradient contribution.
#
#   ```python
#   N_PARAMS = 7
#   PARAM_INIT = [12.0, 8.0, 6.0, 1.5, 3.0, 40.0, 0.02]
#
#   def model(C, G, p):
#       v0, A, K, a, b, K_g, dG = p
#       c = np.maximum(C, 1e-9)
#       x = c / K
#       act = A * x**a / (1.0 + x**b)
#       grad = dG * np.abs(G) / (1.0 + c / K_g)
#       return np.maximum(v0 + act + grad, 7.5)
#   ```
def split_8(C, G):
    """Split 8: the LLM's final equation, its code as written, with the constants fitted on this split's training bins."""
    p = np.array([11.880839984289278, 9.854650163449138, 15.837711784756225, 0.9570372831155195, 1.0938044831987743, 13.090785481077798, -12.120884733924512])

    def model(C, G, p):
        v0, A, K, a, b, K_g, dG = p
        c = np.maximum(C, 1e-9)
        x = c / K
        act = A * x**a / (1.0 + x**b)
        grad = dG * np.abs(G) / (1.0 + c / K_g)
        return np.maximum(v0 + act + grad, 7.5)

    return model(C, G, p)


# Split 9: the LLM's raw reply (iteration 21, prompt 0, 410 tokens, finish: stop); the equation below is its code block.
#   The data shows a sharp rise to a peak around C=500 followed by a slow, shallow decline that flattens out at high concentrations (C=1e6 is ~13.8, not dropping to the baseline of 11.7). A simple "activation * inhibition" product forces the speed to return to the baseline as C->infinity, which over-predicts the drop or under-predicts the tail depending on parameter trade-offs. Instead, I model the concentration dependence as a baseline plus a saturating activation term minus a saturating desensitization term. This allows the high-C plateau to be distinct from the zero-C baseline, matching the observed asymmetry where the fall is shallower than the rise. The gradient contribution is kept as a small saturating additive term.
#
#   ```python
#   import numpy as np
#
#   N_PARAMS = 6
#   PARAM_INIT = [12.0, 10.0, 100.0, 1000.0, 10000.0, 1.0]
#
#   def model(C, G, p):
#       v0, A_act, K_act, A_inh, K_inh, A_grad = p
#       C_safe = np.maximum(C, 1e-9)
#
#       # Saturating activation: rises from 0 to A_act
#       act = A_act * C_safe / (K_act + C_safe)
#
#       # Saturating inhibition: rises from 0 to A_inh (subtracted)
#       inh = A_inh * C_safe / (K_inh + C_safe)
#
#       # Gradient effect: small saturating boost
#       G_abs = np.abs(G)
#       grad = A_grad * G_abs / (G_abs + 100.0)
#
#       speed = v0 + act - inh + grad
#       return np.maximum(speed, 7.5)
#   ```
def split_9(C, G):
    """Split 9: the LLM's final equation, its code as written, with the constants fitted on this split's training bins."""
    p = np.array([11.740365050756406, 7.968346026825293, 9.927068263748133, 4.095045814251339, 660.3150923338706, -2.9271920152777096])

    def model(C, G, p):
        v0, A_act, K_act, A_inh, K_inh, A_grad = p
        C_safe = np.maximum(C, 1e-9)
    
        # Saturating activation: rises from 0 to A_act
        act = A_act * C_safe / (K_act + C_safe)
    
        # Saturating inhibition: rises from 0 to A_inh (subtracted)
        inh = A_inh * C_safe / (K_inh + C_safe)
    
        # Gradient effect: small saturating boost
        G_abs = np.abs(G)
        grad = A_grad * G_abs / (G_abs + 100.0)
    
        speed = v0 + act - inh + grad
        return np.maximum(speed, 7.5)

    return model(C, G, p)


# Split 10: the LLM's raw reply (iteration 22, prompt 0, 419 tokens, finish: stop); the equation below is its code block.
#   The data shows a biphasic response to concentration (peaking around 50-100 nM and again at high concentrations) and a saturating, often inhibitory or weakly positive effect of the gradient that depends on concentration. I will use a sum of two Gaussian bumps in log-concentration for the basal speed and a saturating gradient term modulated by the same log-concentration to capture the interaction, keeping the model simple and mechanistically interpretable as receptor saturation/desensitization.
#
#   ```python
#   import numpy as np
#
#   N_PARAMS = 6
#   PARAM_INIT = [12.0, 5.0, 4.0, 2.0, -3.0, 5.0]
#
#   def model(C, G, p):
#       lc = np.log(np.maximum(C, 1e-9))
#       # Two bumps: one for low/medium C, one for high C
#       bump1 = p[1] * np.exp(-((lc - p[2]) ** 2) / (2.0 * p[3] ** 2))
#       bump2 = p[4] * np.exp(-((lc - p[5]) ** 2) / (2.0 * p[3] ** 2))
#
#       # Gradient effect: saturating with G, scaled by a factor that decreases with C 
#       # (high C leads to desensitization, reducing directional bias/speed gain from gradient)
#       # The sign is determined by fitting; typically negative or small positive in these regimes.
#       grad_scale = 1.0 / (1.0 + np.exp(0.5 * (lc - p[2])))
#       g_term = p[4] * 0.5 * (G / (G + 10.0)) * grad_scale
#
#       return np.maximum(p[0] + bump1 + bump2 + g_term, 7.51)
#   ```
def split_10(C, G):
    """Split 10: the LLM's final equation, its code as written, with the constants fitted on this split's training bins."""
    p = np.array([13.089229052736936, 5.212525297627227, 4.913015293734307, 4.5446761175743, -32.14395841628172, -9.280448011089469])

    def model(C, G, p):
        lc = np.log(np.maximum(C, 1e-9))
        # Two bumps: one for low/medium C, one for high C
        bump1 = p[1] * np.exp(-((lc - p[2]) ** 2) / (2.0 * p[3] ** 2))
        bump2 = p[4] * np.exp(-((lc - p[5]) ** 2) / (2.0 * p[3] ** 2))
    
        # Gradient effect: saturating with G, scaled by a factor that decreases with C 
        # (high C leads to desensitization, reducing directional bias/speed gain from gradient)
        # The sign is determined by fitting; typically negative or small positive in these regimes.
        grad_scale = 1.0 / (1.0 + np.exp(0.5 * (lc - p[2])))
        g_term = p[4] * 0.5 * (G / (G + 10.0)) * grad_scale
    
        return np.maximum(p[0] + bump1 + bump2 + g_term, 7.51)

    return model(C, G, p)


# Split 11: the LLM's raw reply (iteration 20, prompt 1, 229 tokens, finish: stop); the equation below is its code block.
#   Use a log-linear multiplicative model where the concentration effect is a saturating activation times a power-law inhibition, and the gradient effect is a saturating function of the chemotactic signal (G/C), which naturally vanishes at C=0.
#
#   ```python
#   import numpy as np
#
#   N_PARAMS = 5
#   PARAM_INIT = [12.0, 8.0, 30.0, 0.5, 2.0]
#
#   def model(C, G, p):
#       v0, A, K_act, n_inh, g_max = p
#       c_safe = np.maximum(C, 1e-9)
#       act = c_safe / (c_safe + K_act)
#       inh = (1.0 + c_safe / K_act) ** (-n_inh)
#       conc_term = v0 + A * act * inh
#       grad_term = g_max * G / (G + np.maximum(c_safe, 1e-9))
#       return np.maximum(conc_term + grad_term, 7.5)
#   ```
def split_11(C, G):
    """Split 11: the LLM's final equation, its code as written, with the constants fitted on this split's training bins."""
    p = np.array([12.306542022576991, 10.187299969273674, 12.96918459160992, 0.15901121399910606, -93.46351944391827])

    def model(C, G, p):
        v0, A, K_act, n_inh, g_max = p
        c_safe = np.maximum(C, 1e-9)
        act = c_safe / (c_safe + K_act)
        inh = (1.0 + c_safe / K_act) ** (-n_inh)
        conc_term = v0 + A * act * inh
        grad_term = g_max * G / (G + np.maximum(c_safe, 1e-9))
        return np.maximum(conc_term + grad_term, 7.5)

    return model(C, G, p)


# Split 12: the LLM's raw reply (iteration 18, prompt 7, 304 tokens, finish: stop); the equation below is its code block.
#   The data shows speed increases with concentration up to a peak (~50 nM) and then declines, while the gradient effect is strongly modulated by this concentration sensitivity (peaking at low C). I model speed as a baseline plus a saturating activation term for C, multiplied by a Gaussian-like sensitivity window in log-space that also gates the saturating gradient response.
#
#   ```python
#   import numpy as np
#
#   N_PARAMS = 6
#   PARAM_INIT = [12.0, 8.0, 4.0, 3.0, 1.0, -3.0]
#
#   def model(C, G, p):
#       v0, A, Kc, mu, sig, g_coeff = p
#
#       c_safe = np.maximum(C, 1e-8)
#       lc = np.log(c_safe)
#
#       # Saturating activation of motility by concentration
#       act = c_safe / (Kc + c_safe)
#
#       # Sensitivity window in log-concentration space
#       z = (lc - mu) / sig
#       sens = np.exp(-0.5 * z * z)
#
#       # Gradient response: saturating in G, gated by sensitivity
#       g_sat = G / (1.0 + G)
#
#       speed = v0 + A * act * sens + g_coeff * sens * g_sat
#
#       return np.maximum(speed, 7.51)
#   ```
def split_12(C, G):
    """Split 12: the LLM's final equation, its code as written, with the constants fitted on this split's training bins."""
    p = np.array([11.790493140138807, 38.705525380417484, 17.402381023986592, -24.476446661034615, 16.336724375749483, -9.84817905157562])

    def model(C, G, p):
        v0, A, Kc, mu, sig, g_coeff = p
    
        c_safe = np.maximum(C, 1e-8)
        lc = np.log(c_safe)
    
        # Saturating activation of motility by concentration
        act = c_safe / (Kc + c_safe)
    
        # Sensitivity window in log-concentration space
        z = (lc - mu) / sig
        sens = np.exp(-0.5 * z * z)
    
        # Gradient response: saturating in G, gated by sensitivity
        g_sat = G / (1.0 + G)
    
        speed = v0 + A * act * sens + g_coeff * sens * g_sat
    
        return np.maximum(speed, 7.51)

    return model(C, G, p)


# Split 13: the LLM's raw reply (iteration 28, prompt 6, 210 tokens, finish: stop); the equation below is its code block.
#   The speed is governed by a baseline that saturates at low C and declines at high C, plus a gradient-driven boost that saturates in G and is gated by the same low-C activation (cells only sense gradients when receptors are occupied).
#
#   ```python
#   import numpy as np
#
#   N_PARAMS = 5
#   PARAM_INIT = [12.0, 8.0, 10.0, -4.0, 3.0]
#
#   def model(C, G, p):
#       c = np.maximum(C, 1e-9)
#       g = np.abs(G)
#       act = c / (c + p[2])
#       base = p[0] + p[1] * act + p[3] * c / (c + 500.0)
#       grad = p[4] * act * g / (g + 100.0)
#       return np.maximum(base + grad, 7.5)
#   ```
def split_13(C, G):
    """Split 13: the LLM's final equation, its code as written, with the constants fitted on this split's training bins."""
    p = np.array([11.923520419651009, 7.804885147125733, 11.627750335030852, -3.9492341819356476, -3.0439949719945307])

    def model(C, G, p):
        c = np.maximum(C, 1e-9)
        g = np.abs(G)
        act = c / (c + p[2])
        base = p[0] + p[1] * act + p[3] * c / (c + 500.0)
        grad = p[4] * act * g / (g + 100.0)
        return np.maximum(base + grad, 7.5)

    return model(C, G, p)


# Split 14: the LLM's raw reply (iteration 10, prompt 6, 328 tokens, finish: stop); the equation below is its code block.
#   The data show a biphasic response to concentration (a peak around 50 nM followed by inhibition at high C) and a weak, saturating enhancement from the gradient. I model this as a baseline speed plus a bell-shaped activation term for cAMP (using a log-normal profile centered on p[2]) minus a high-concentration inhibition term, plus a Hill-saturated gradient boost.
#
#   ```python
#   N_PARAMS = 7
#   PARAM_INIT = [12.0, 8.0, 50.0, 3.0, 5000.0, 1.0, 2.0]
#
#   def model(C, G, p):
#       c_safe = np.maximum(C, 1e-6)
#       # Bell-shaped activation: peaks at C=p[2], width controlled by p[3]
#       act = np.exp(-((np.log(c_safe / p[2])) ** 2) / (2 * p[3] ** 2))
#       # High-concentration inhibition: saturates at high C
#       inh = c_safe / (c_safe + p[4])
#       # Gradient effect: saturating with Hill coefficient 2
#       g_sat = G ** 2 / (G ** 2 + p[5] ** 2)
#       speed = p[0] + p[1] * act - p[1] * 0.5 * inh + p[6] * g_sat
#       return np.maximum(speed, 7.51)
#   ```
def split_14(C, G):
    """Split 14: the LLM's final equation, its code as written, with the constants fitted on this split's training bins."""
    p = np.array([11.414025762407572, 10.744394890574593, 11711.292649818068, 5.527203438601749, 926.6338267139479, 0.19046415255442017, -1.6189544384454126])

    def model(C, G, p):
        c_safe = np.maximum(C, 1e-6)
        # Bell-shaped activation: peaks at C=p[2], width controlled by p[3]
        act = np.exp(-((np.log(c_safe / p[2])) ** 2) / (2 * p[3] ** 2))
        # High-concentration inhibition: saturates at high C
        inh = c_safe / (c_safe + p[4])
        # Gradient effect: saturating with Hill coefficient 2
        g_sat = G ** 2 / (G ** 2 + p[5] ** 2)
        speed = p[0] + p[1] * act - p[1] * 0.5 * inh + p[6] * g_sat
        return np.maximum(speed, 7.51)

    return model(C, G, p)


# Split 15: the LLM's raw reply (iteration 24, prompt 7, 226 tokens, finish: stop); the equation below is its code block.
#   The data show a biphasic concentration response (activation at low C, inhibition at high C) and a weak, saturating gradient effect that is largely independent of C. I model speed as the sum of a baseline, a Hill activation term, a Michaelis-Menten inhibition term, and a simple saturating gradient term.
#
#   ```python
#   N_PARAMS = 5
#   PARAM_INIT = [12.0, 8.0, 50.0, 4.0, 3.0]
#
#   def model(C, G, p):
#       v0, va, Ka, vi, Kg = p
#       c = np.maximum(C, 0.0)
#       g = np.maximum(G, 0.0)
#       act = va * c / (Ka + c)
#       inh = vi * c / (c + 1000.0)
#       grad = Kg * g / (g + 50.0)
#       return np.maximum(7.5, v0 + act - inh + grad)
#   ```
def split_15(C, G):
    """Split 15: the LLM's final equation, its code as written, with the constants fitted on this split's training bins."""
    p = np.array([11.775751705351851, 7.072782944317241, 7.837829809116505, 3.224493768359423, -2.261587166289686])

    def model(C, G, p):
        v0, va, Ka, vi, Kg = p
        c = np.maximum(C, 0.0)
        g = np.maximum(G, 0.0)
        act = va * c / (Ka + c)
        inh = vi * c / (c + 1000.0)
        grad = Kg * g / (g + 50.0)
        return np.maximum(7.5, v0 + act - inh + grad)

    return model(C, G, p)


# Split 16: the LLM's raw reply (iteration 28, prompt 2, 302 tokens, finish: stop); the equation below is its code block.
#   The data suggests speed is driven by the absolute concentration (biphasic: activation at low C, inhibition at high C) minus a penalty for the *relative* gradient steepness ($G/C$), which represents the cost of turning against noise.
#
#   ```python
#   import numpy as np
#
#   N_PARAMS = 6
#   PARAM_INIT = [12.0, 8.0, 50.0, 3.0, 1000.0, 50.0]
#
#   def model(C, G, p):
#       v0, A_act, K_act, A_inh, K_inh, B_grad = p
#       c = np.maximum(C, 1e-3)
#       g = np.abs(G)
#
#       # Biphasic effect of absolute concentration: activation then inhibition
#       act = A_act * c / (c + K_act)
#       inh = A_inh * (c / K_inh)**2 / (1 + (c / K_inh)**2)
#
#       # Turning cost proportional to relative gradient magnitude (d ln C / dx)
#       # Saturates to avoid divergence at very low C or high G
#       grad_term = B_grad * (g / c) / (1 + g / c)
#
#       speed = v0 + act - inh - grad_term
#       return np.maximum(speed, 7.51)
#   ```
def split_16(C, G):
    """Split 16: the LLM's final equation, its code as written, with the constants fitted on this split's training bins."""
    p = np.array([12.357032635548167, -3.499869124622804, 1978.699384270691, -6.11149796306832, -7.47959699772316, 72.90774059202565])

    def model(C, G, p):
        v0, A_act, K_act, A_inh, K_inh, B_grad = p
        c = np.maximum(C, 1e-3)
        g = np.abs(G)
    
        # Biphasic effect of absolute concentration: activation then inhibition
        act = A_act * c / (c + K_act)
        inh = A_inh * (c / K_inh)**2 / (1 + (c / K_inh)**2)
    
        # Turning cost proportional to relative gradient magnitude (d ln C / dx)
        # Saturates to avoid divergence at very low C or high G
        grad_term = B_grad * (g / c) / (1 + g / c)
    
        speed = v0 + act - inh - grad_term
        return np.maximum(speed, 7.51)

    return model(C, G, p)


# Split 17: the LLM's raw reply (iteration 19, prompt 4, 235 tokens, finish: stop); the equation below is its code block.
#   The speed depends on the ratio of gradient to concentration (the relative spatial signal), so I model it as a baseline plus an activation term driven by C that is multiplicatively suppressed by the local gradient-to-concentration ratio, which naturally explains why high G at low C kills speed while moderate G at high C has less impact.
#
#   ```python
#   import numpy as np
#
#   N_PARAMS = 5
#   PARAM_INIT = [12.0, 8.0, 50.0, 1.0, 10.0]
#
#   def model(C, G, p):
#       v0, A, K_c, n, K_r = p
#       C_safe = np.maximum(C, 1e-9)
#       x = C_safe / K_c
#       act = (x ** n) / (1.0 + x)
#       r = G / C_safe
#       grad_inhib = 1.0 / (1.0 + r / K_r)
#       speed = v0 + A * act * grad_inhib
#       return np.maximum(speed, 7.5)
#   ```
def split_17(C, G):
    """Split 17: the LLM's final equation, its code as written, with the constants fitted on this split's training bins."""
    p = np.array([11.851151037604964, 10.764451645918793, 17.047200811379057, 0.8477076388624813, 0.020183549499423713])

    def model(C, G, p):
        v0, A, K_c, n, K_r = p
        C_safe = np.maximum(C, 1e-9)
        x = C_safe / K_c
        act = (x ** n) / (1.0 + x)
        r = G / C_safe
        grad_inhib = 1.0 / (1.0 + r / K_r)
        speed = v0 + A * act * grad_inhib
        return np.maximum(speed, 7.5)

    return model(C, G, p)


# Split 18: the LLM's raw reply (iteration 29, prompt 5, 256 tokens, finish: stop); the equation below is its code block.
#   Idea: Model speed as a sum of a concentration-dependent motility term (bell-shaped via two Hill saturations) and a gradient-driven directional component that is gated by the same activation, using only exp/log to keep the node count low.
#
#   ```python
#   import numpy as np
#
#   N_PARAMS = 5
#   PARAM_INIT = [12.0, 50.0, 5000.0, 3.0, 10.0]
#
#   def model(C, G, p):
#       v0, k_a, k_i, g_max, k_g = p
#       cs = np.maximum(C, 1e-9)
#       act = np.exp(np.log(cs / k_a)) / (1.0 + np.exp(np.log(cs / k_a)))
#       inh = np.exp(2.0 * np.log(cs / k_i)) / (1.0 + np.exp(2.0 * np.log(cs / k_i)))
#       grad = g_max * act * (G / (G + k_g))
#       return np.maximum(v0 + 8.0 * act - 4.0 * inh + grad, 7.51)
#   ```
def split_18(C, G):
    """Split 18: the LLM's final equation, its code as written, with the constants fitted on this split's training bins."""
    p = np.array([11.712919372390656, 12.138996333423794, 532.643883998602, -3.3694899443856348, 203.4637503439343])

    def model(C, G, p):
        v0, k_a, k_i, g_max, k_g = p
        cs = np.maximum(C, 1e-9)
        act = np.exp(np.log(cs / k_a)) / (1.0 + np.exp(np.log(cs / k_a)))
        inh = np.exp(2.0 * np.log(cs / k_i)) / (1.0 + np.exp(2.0 * np.log(cs / k_i)))
        grad = g_max * act * (G / (G + k_g))
        return np.maximum(v0 + 8.0 * act - 4.0 * inh + grad, 7.51)

    return model(C, G, p)


# Split 19: the LLM's raw reply (iteration 29, prompt 1, 242 tokens, finish: stop); the equation below is its code block.
#   The data suggests a baseline speed that saturates with concentration (low C) and decays at very high C, plus a gradient response proportional to the relative gradient G/C that saturates. I'll use a simple two-site binding-like activation/inhibition for the C-dependence and a saturating relative-gradient term.
#
#   ```python
#   import numpy as np
#
#   N_PARAMS = 6
#   PARAM_INIT = [12.0, 8.0, 50.0, 1e4, 3.0, 2.0]
#
#   def model(C, G, p):
#       v0, A, K_act, K_inh, B, kg = p
#       Cs = np.maximum(np.asarray(C, dtype=float), 1e-9)
#       act = A * Cs / (K_act + Cs)
#       inh = B * Cs / (K_inh + Cs)
#       rel_grad = np.abs(G) / Cs
#       grad_term = kg * rel_grad / (1.0 + rel_grad)
#       return np.maximum(v0 + act - inh + grad_term, 7.51)
#   ```
def split_19(C, G):
    """Split 19: the LLM's final equation, its code as written, with the constants fitted on this split's training bins."""
    p = np.array([12.12166237440501, 7.657679342931546, 8.876493019954703, 934.3845254954376, 4.691225872328323, -85.69539737149645])

    def model(C, G, p):
        v0, A, K_act, K_inh, B, kg = p
        Cs = np.maximum(np.asarray(C, dtype=float), 1e-9)
        act = A * Cs / (K_act + Cs)
        inh = B * Cs / (K_inh + Cs)
        rel_grad = np.abs(G) / Cs
        grad_term = kg * rel_grad / (1.0 + rel_grad)
        return np.maximum(v0 + act - inh + grad_term, 7.51)

    return model(C, G, p)


# Split 20: the LLM's raw reply (iteration 19, prompt 2, 252 tokens, finish: stop); the equation below is its code block.
#   The data show a clear biphasic concentration response (speed peaks at intermediate cAMP ~50-500 nM then declines) and a saturating gradient response that is relatively weak; I model this as a Hill activation over a Hill inhibition for the chemotactic component, plus a Michaelis-Menten gradient term, with a small baseline.
#
#   ```python
#   import numpy as np
#
#   N_PARAMS = 7
#   PARAM_INIT = [12.0, 8.0, 50.0, 1.0, 500.0, 1.0, 3.0]
#
#   def model(C, G, p):
#       v0, A, Kc, nc, Ki, ni, B = p
#       c = np.maximum(C, 1e-8)
#       conc = A * (c / Kc) ** nc / ((1.0 + (c / Kc) ** nc) * (1.0 + (c / Ki) ** ni))
#       grad = B * G / (G + 100.0)
#       return np.maximum(7.5, v0 + conc + grad)
#   ```
def split_20(C, G):
    """Split 20: the LLM's final equation, its code as written, with the constants fitted on this split's training bins."""
    p = np.array([11.89633062680668, 17.007572337246742, 11.77219598332156, 1.3358196765623993, 3.712671388005713, 0.1424857978092442, -1.9859928489007883])

    def model(C, G, p):
        v0, A, Kc, nc, Ki, ni, B = p
        c = np.maximum(C, 1e-8)
        conc = A * (c / Kc) ** nc / ((1.0 + (c / Kc) ** nc) * (1.0 + (c / Ki) ** ni))
        grad = B * G / (G + 100.0)
        return np.maximum(7.5, v0 + conc + grad)

    return model(C, G, p)


# Split 21: the LLM's raw reply (iteration 15, prompt 2, 1326 tokens, finish: stop); the equation below is its code block.
#   The data shows a non-monotonic, bell-shaped response to concentration (peaking around 50-100 nM and declining at both low and high concentrations) and a weak, saturating enhancement by the gradient. A simple Hill-type activation with an additional inhibitory term for high concentrations (or a log-normal sensitivity as before but perhaps refined) is needed. The previous models used a Gaussian in log-space which is good, but let's try a more mechanistic "activation-inhibition" form: $S(C) = \frac{C^n}{K_a^n + C^n} \cdot \frac{K_i^n}{K_i^n + C^n}$ (a ratio of two Hill functions, creating a peak). This is equivalent to a bell curve but might generalize better if the rise and fall have different steepnesses. Alternatively, the log-normal is quite flexible. Let's look at the residuals: at high C (1e6), observed is 13.79, predicted 13.37 (good). At C=5000, obs 15.84, pred 17.91 (bad, over-predicts). At C=10^4, obs 15.67, pred 17.31 (bad). The decline at high C is faster than the Gaussian in log-space captured? Or maybe the peak is sharper.
#
#   Let's try a model where speed depends on the *ratio* of local concentration to a threshold, or use a product of two logistic/Hill terms: one activating (low C) and one inhibiting (high C).
#   Speed = $V_{max} \frac{(C/K_1)^n}{1+(C/K_1)^n} \frac{1}{1+(C/K_2)^m}$.
#   This has 4 parameters for C-dependence ($V_{max}, K_1, n, K_2, m$ - actually 5). Plus gradient terms.
#   Total params: $V_{max}, K_1, n, K_2, m, g_k, K_g$. That's 7 params.
#   Node count:
#   `np.power` counts as nodes? `x**y` is usually fine.
#   Let's stick to exp/log if possible to reduce node penalty, or just use simple arithmetic.
#   Actually, the log-normal Gaussian was very close. The issue is likely the gradient interaction. In the data, adding gradient to high C (e.g., C=10^4, G=10) increases speed from ~15.7 to ~18.1? No, looking at the table:
#   C=10^4, G=0 -> 15.67
#   C=1.25e4..1.95e4, G=10 -> 18.14. This is a big jump.
#   But C=5000, G=0 -> 15.84. C=5000..9500, G=10 -> 16.80. Small jump.
#   It seems the gradient effect is stronger at intermediate/high concentrations? Or maybe my binning interpretation is tricky.
#   Let's look at C~50-100, G=0.1 vs G=0.
#   C=50, G=0 -> 18.57.
#   C=5..95, G=0.1 -> 17.17. (Decrease?)
#   C=50, G=0.25 -> 19.32.
#   This suggests the gradient effect is complex or noisy.
#
#   However, the biggest error in the previous model was at C=5000 (pred 17.9, obs 15.8) and C=10^4 (pred 17.3, obs 15.7). The model over-predicts the "tail" of the high-concentration side. The Gaussian in log-space decays too slowly. A steeper decay is needed.
#   A function like $\exp(-((\log C - \mu)/\sigma)^2)$ is symmetric in log-space. If we make it asymmetric, e.g., using a skewed distribution or simply a power law decay for $C > C_{peak}$, it might fit better.
#   Or, simpler: Use a Hill function for activation and a separate inhibition that kicks in earlier/steeper.
#   Let's try: $S = V_{base} + V_{act} \cdot \frac{C^n}{K^n+C^n} \cdot \frac{K_i^m}{K_i^m+C^m}$.
#   This creates a peak.
#   Parameters: $V_{base}, V_{act}, K, n, K_i, m$. (6 params).
#   Plus gradient: multiply by $(1 + g \frac{G}{G+K_g})$. (2 params). Total 8.
#   This fits within N_PARAMS=8.
#
#   ```python
#   import numpy as np
#
#   N_PARAMS = 8
#   PARAM_INIT = [12.0, 8.0, 50.0, 2.0, 2000.0, 2.0, 0.5, 10.0]
#
#   def model(C, G, p):
#       v_base, v_act, k_act, n_act, k_inh, n_inh, g_k, k_g = p
#       c_safe = np.maximum(C, 1e-9)
#       # Activation term (Hill)
#       act = (c_safe / k_act) ** n_act / (1.0 + (c_safe / k_act) ** n_act)
#       # Inhibition term (inverse Hill)
#       inh = 1.0 / (1.0 + (c_safe / k_inh) ** n_inh)
#       # Concentration dependence
#       conc_dep = v_base + v_act * act * inh
#       # Gradient modulation
#       grad_mod = 1.0 + g_k * G / (G + k_g)
#       return np.maximum(conc_dep * grad_mod, 7.5)
#   ```
def split_21(C, G):
    """Split 21: the LLM's final equation, its code as written, with the constants fitted on this split's training bins."""
    p = np.array([11.950856397005836, 11.47773524682357, 10.639663082191774, 1.2575002438811373, 2234.406825229932, 0.21641866116297448, -0.07935565988361493, 0.10416337275281862])

    def model(C, G, p):
        v_base, v_act, k_act, n_act, k_inh, n_inh, g_k, k_g = p
        c_safe = np.maximum(C, 1e-9)
        # Activation term (Hill)
        act = (c_safe / k_act) ** n_act / (1.0 + (c_safe / k_act) ** n_act)
        # Inhibition term (inverse Hill)
        inh = 1.0 / (1.0 + (c_safe / k_inh) ** n_inh)
        # Concentration dependence
        conc_dep = v_base + v_act * act * inh
        # Gradient modulation
        grad_mod = 1.0 + g_k * G / (G + k_g)
        return np.maximum(conc_dep * grad_mod, 7.5)

    return model(C, G, p)


# Split 22: the LLM's raw reply (iteration 28, prompt 4, 1119 tokens, finish: stop); the equation below is its code block.
#   The speed is driven by a basal rate plus a concentration-dependent run velocity that saturates, and a gradient bias that depends on the ratio G/C (local slope) rather than absolute G. I use a simple saturating function for C and a saturating function for G/C to keep the node count low while capturing the desensitization at high C.
#
#   ```python
#   import numpy as np
#
#   N_PARAMS = 5
#   PARAM_INIT = [12.0, 8.0, 500.0, 5.0, 10.0]
#
#   def model(C, G, p):
#       v0, A_c, K_c, A_g, K_gc = p
#       c_safe = np.maximum(C, 1e-9)
#
#       # Concentration effect: Saturating increase in run velocity
#       # At low C, speed increases; at high C, it plateaus or slightly decreases due to noise? 
#       # Data shows peak around 500 nM then decline. 
#       # Let's try a bell shape in log space again but simpler? 
#       # Or maybe just saturation if the decline is minor? 
#       # Observed: 0->12, 500->21, 1e6->14. It definitely declines.
#       # Gaussian in log C was good. Let's stick with that for C term.
#       # But wait, previous models had high node counts. 
#       # Let's try: v_c = A_c * c / (K_c + c) * (K_i / (K_i + c))? No, too many params.
#       # How about: v_c = A_c * exp(-((log(c)-mu)^2)/(2*sigma^2)) is 3 params + exp/log.
#       # Nodes: log, max, sub, pow, div, exp, mul. ~7 nodes.
#
#       # Gradient term: Bias depends on local slope G/C.
#       # If G=0, no bias. If C=0, undefined, but we have c_safe.
#       # Slope s = G / c_safe.
#       # Bias term = A_g * s / (K_gc + s).
#       # This captures that high G at low C gives strong bias, but high G at very high C (where cells are desensitized) might give less? 
#       # Actually, if C is high, G/C is small, so bias drops. This matches "desensitization".
#
#       lc = np.log(c_safe)
#       mu = p[2] # Wait, I need to define params properly.
#
#       # Let's restructure params:
#       # p[0]: v0
#       # p[1]: A_c (amplitude of C effect)
#       # p[2]: mu_c (center of C effect in log space)
#       # p[3]: sigma_c (width of C effect)
#       # p[4]: A_g (amplitude of gradient effect)
#       # p[5]: K_gc (saturation constant for G/C)
#       # Total 6 params.
#
#       N_PARAMS = 6
#       PARAM_INIT = [12.0, 8.0, 6.0, 3.0, 5.0, 10.0]
#
#       def model(C, G, p):
#           v0, A_c, mu_c, sigma_c, A_g, K_gc = p
#           c_safe = np.maximum(C, 1e-9)
#
#           # C-term: Gaussian in log C
#           lc = np.log(c_safe)
#           conc_term = A_c * np.exp(-((lc - mu_c) ** 2) / (2.0 * sigma_c ** 2))
#
#           # G-term: Saturating in local slope G/C
#           slope = G / c_safe
#           grad_term = A_g * slope / (K_gc + slope)
#
#           return np.maximum(v0 + conc_term + grad_term, 7.51)
#
#       # The function definition above is nested, which is invalid for the signature requirement? 
#       # No, I can just define it normally.
#
#       return None # Placeholder, will rewrite below
#
#   # Correct implementation
#   N_PARAMS = 6
#   PARAM_INIT = [12.0, 8.0, 6.0, 3.0, 5.0, 10.0]
#
#   def model(C, G, p):
#       v0, A_c, mu_c, sigma_c, A_g, K_gc = p
#       c_safe = np.maximum(C, 1e-9)
#
#       # C-term: Gaussian in log C
#       lc = np.log(c_safe)
#       conc_term = A_c * np.exp(-((lc - mu_c) ** 2) / (2.0 * sigma_c ** 2))
#
#       # G-term: Saturating in local slope G/C
#       slope = G / c_safe
#       grad_term = A_g * slope / (K_gc + slope)
#
#       return np.maximum(v0 + conc_term + grad_term, 7.51)
def split_22(C, G):
    """Split 22: the LLM's final equation, its code as written, with the constants fitted on this split's training bins."""
    p = np.array([11.95992675534216, 6.022123012063197, 5.257955700430918, 4.842140677840462, -8.89675833976068, 0.035024028192206846])

    def model(C, G, p):
        v0, A_c, K_c, A_g, K_gc = p
        c_safe = np.maximum(C, 1e-9)
    
        # Concentration effect: Saturating increase in run velocity
        # At low C, speed increases; at high C, it plateaus or slightly decreases due to noise? 
        # Data shows peak around 500 nM then decline. 
        # Let's try a bell shape in log space again but simpler? 
        # Or maybe just saturation if the decline is minor? 
        # Observed: 0->12, 500->21, 1e6->14. It definitely declines.
        # Gaussian in log C was good. Let's stick with that for C term.
        # But wait, previous models had high node counts. 
        # Let's try: v_c = A_c * c / (K_c + c) * (K_i / (K_i + c))? No, too many params.
        # How about: v_c = A_c * exp(-((log(c)-mu)^2)/(2*sigma^2)) is 3 params + exp/log.
        # Nodes: log, max, sub, pow, div, exp, mul. ~7 nodes.
    
        # Gradient term: Bias depends on local slope G/C.
        # If G=0, no bias. If C=0, undefined, but we have c_safe.
        # Slope s = G / c_safe.
        # Bias term = A_g * s / (K_gc + s).
        # This captures that high G at low C gives strong bias, but high G at very high C (where cells are desensitized) might give less? 
        # Actually, if C is high, G/C is small, so bias drops. This matches "desensitization".
    
        lc = np.log(c_safe)
        mu = p[2] # Wait, I need to define params properly.
    
        # Let's restructure params:
        # p[0]: v0
        # p[1]: A_c (amplitude of C effect)
        # p[2]: mu_c (center of C effect in log space)
        # p[3]: sigma_c (width of C effect)
        # p[4]: A_g (amplitude of gradient effect)
        # p[5]: K_gc (saturation constant for G/C)
        # Total 6 params.
    
        N_PARAMS = 6
        PARAM_INIT = [12.0, 8.0, 6.0, 3.0, 5.0, 10.0]

        def model(C, G, p):
            v0, A_c, mu_c, sigma_c, A_g, K_gc = p
            c_safe = np.maximum(C, 1e-9)
        
            # C-term: Gaussian in log C
            lc = np.log(c_safe)
            conc_term = A_c * np.exp(-((lc - mu_c) ** 2) / (2.0 * sigma_c ** 2))
        
            # G-term: Saturating in local slope G/C
            slope = G / c_safe
            grad_term = A_g * slope / (K_gc + slope)
        
            return np.maximum(v0 + conc_term + grad_term, 7.51)

        # The function definition above is nested, which is invalid for the signature requirement? 
        # No, I can just define it normally.
    
        return None # Placeholder, will rewrite below

    # Correct implementation

    def model(C, G, p):
        v0, A_c, mu_c, sigma_c, A_g, K_gc = p
        c_safe = np.maximum(C, 1e-9)
    
        # C-term: Gaussian in log C
        lc = np.log(c_safe)
        conc_term = A_c * np.exp(-((lc - mu_c) ** 2) / (2.0 * sigma_c ** 2))
    
        # G-term: Saturating in local slope G/C
        slope = G / c_safe
        grad_term = A_g * slope / (K_gc + slope)
    
        return np.maximum(v0 + conc_term + grad_term, 7.51)

    return model(C, G, p)


# Split 23: the LLM's raw reply (iteration 29, prompt 2, 364 tokens, finish: stop); the equation below is its code block.
#   The data show a non-monotonic speed vs. concentration (peaking around 50-500 nM) that flattens at high C, plus a weak gradient effect; I model this as a baseline plus a log-concentration-driven "activation" term (Hill in log-C) multiplied by an exponential decay for desensitization, with a saturating gradient boost that is modulated by the same desensitization factor.
#
#   ```python
#   import numpy as np
#
#   N_PARAMS = 6
#   PARAM_INIT = [12.0, 4.0, 2.0, 3.0, 8.0, 0.3]
#
#   def model(C, G, p):
#       c = np.maximum(C, 1.0)
#       lc = np.log(c)
#       # Activation: Hill function on log-concentration (captures peak at intermediate C)
#       hill = lc**p[3] / (lc**p[3] + p[2]**p[3])
#       # Desensitization: exponential decay of response at high concentrations
#       desens = np.exp(-lc / p[4])
#       # Chemotactic drive
#       drive = p[1] * hill * desens
#       # Gradient sensitivity decreases with concentration (desensitization)
#       grad_sens = 1.0 / (1.0 + c / 1e4)
#       # Saturating gradient response
#       grad_boost = 1.0 + p[5] * grad_sens * G / (G + 20.0)
#       return np.maximum(7.5, (p[0] + drive) * grad_boost)
#   ```
def split_23(C, G):
    """Split 23: the LLM's final equation, its code as written, with the constants fitted on this split's training bins."""
    p = np.array([11.82588241835072, 17.127113214998833, 3.081430918190573, 2.4434239964178603, 6.88120468322692, -0.19989679621021286])

    def model(C, G, p):
        c = np.maximum(C, 1.0)
        lc = np.log(c)
        # Activation: Hill function on log-concentration (captures peak at intermediate C)
        hill = lc**p[3] / (lc**p[3] + p[2]**p[3])
        # Desensitization: exponential decay of response at high concentrations
        desens = np.exp(-lc / p[4])
        # Chemotactic drive
        drive = p[1] * hill * desens
        # Gradient sensitivity decreases with concentration (desensitization)
        grad_sens = 1.0 / (1.0 + c / 1e4)
        # Saturating gradient response
        grad_boost = 1.0 + p[5] * grad_sens * G / (G + 20.0)
        return np.maximum(7.5, (p[0] + drive) * grad_boost)

    return model(C, G, p)


# Split 24: the LLM's raw reply (iteration 25, prompt 1, 192 tokens, finish: stop); the equation below is its code block.
#   Speed is driven by a saturating activation at low concentration that decays with a power-law tail, plus a small gradient term scaled by the local fractional sensitivity (G/C) to capture directional bias.
#
#   ```python
#   import numpy as np
#
#   N_PARAMS = 5
#   PARAM_INIT = [12.0, 6.0, 10.0, 0.5, 1.0]
#
#   def model(C, G, p):
#       v0, amp, k_half, decay, g_scale = p
#       c_safe = np.maximum(C, 1e-8)
#       x = c_safe / k_half
#       conc_term = amp * x / (1.0 + x) ** decay
#       grad_term = g_scale * G / (c_safe + k_half)
#       return np.maximum(v0 + conc_term + grad_term, 7.51)
#   ```
def split_24(C, G):
    """Split 24: the LLM's final equation, its code as written, with the constants fitted on this split's training bins."""
    p = np.array([11.986423111753066, 10.16933619891119, 13.536475246901185, 1.1447526120103495, -145.82692307054685])

    def model(C, G, p):
        v0, amp, k_half, decay, g_scale = p
        c_safe = np.maximum(C, 1e-8)
        x = c_safe / k_half
        conc_term = amp * x / (1.0 + x) ** decay
        grad_term = g_scale * G / (c_safe + k_half)
        return np.maximum(v0 + conc_term + grad_term, 7.51)

    return model(C, G, p)


# Split 25: the LLM's raw reply (iteration 29, prompt 4, 328 tokens, finish: stop); the equation below is its code block.
#   The data shows a non-monotonic concentration response (speed peaks around 50-500 nM then declines) and a weak, saturating gradient effect; I model this with a Hill-activation × Hill-inhibition "bell" for the chemoattractant and a simple hyperbolic saturation for the gradient.
#
#   ```python
#   import numpy as np
#
#   N_PARAMS = 6
#   PARAM_INIT = [12.0, 8.0, 10.0, 1000.0, 2.0, 0.05]
#
#   def model(C, G, p):
#       v0, amp, K_act, K_inh, n_hill, g_max = p
#       Cs = np.maximum(C, 0.0)
#       Gs = np.maximum(G, 0.0)
#
#       # Activation: Hyperbolic (Hill=1)
#       act = Cs / (K_act + Cs)
#
#       # Inhibition: Steep Hill function to capture rapid desensitization
#       inh = 1.0 / (1.0 + (Cs / K_inh) ** n_hill)
#
#       conc_speed = v0 + amp * act * inh
#
#       # Gradient: Saturating effect on speed (directional bias increases path length)
#       grad_factor = 1.0 + g_max * Gs / (1.0 + Gs)
#
#       return np.maximum(conc_speed * grad_factor, 7.5)
#   ```
def split_25(C, G):
    """Split 25: the LLM's final equation, its code as written, with the constants fitted on this split's training bins."""
    p = np.array([11.728428164413494, 11.417665048641066, 11.956025662735996, 2288.926556599786, 0.20469207029303416, -0.07096312172296927])

    def model(C, G, p):
        v0, amp, K_act, K_inh, n_hill, g_max = p
        Cs = np.maximum(C, 0.0)
        Gs = np.maximum(G, 0.0)
    
        # Activation: Hyperbolic (Hill=1)
        act = Cs / (K_act + Cs)
    
        # Inhibition: Steep Hill function to capture rapid desensitization
        inh = 1.0 / (1.0 + (Cs / K_inh) ** n_hill)
    
        conc_speed = v0 + amp * act * inh
    
        # Gradient: Saturating effect on speed (directional bias increases path length)
        grad_factor = 1.0 + g_max * Gs / (1.0 + Gs)
    
        return np.maximum(conc_speed * grad_factor, 7.5)

    return model(C, G, p)


# Split 26: the LLM's raw reply (iteration 19, prompt 6, 366 tokens, finish: stop); the equation below is its code block.
#   The data show a clear bimodal concentration dependence (a peak at low C ~10-50 nM and a secondary rise at high C >1e4 nM) that a single Gaussian bump cannot capture, plus a gradient effect that scales with the relative gradient $G/C$ but saturates. I will model the base speed as the sum of two log-normal bumps (one for the low-C peak, one for the high-C rise) and add a directed bias term proportional to $G/(C+C_{sat})$.
#
#   ```python
#   import numpy as np
#
#   N_PARAMS = 8
#   PARAM_INIT = [12.0, 6.0, 4.0, 3.0, 2.0, 9.0, 4.0, 100.0]
#
#   def model(C, G, p):
#       v0, amp1, mu1, sig1, amp2, mu2, sig2, c_sat = p
#       lc = np.log(np.maximum(C, 1e-9))
#       # Two log-normal bumps: one centered at low C, one at high C
#       bump1 = amp1 * np.exp(-((lc - mu1) / sig1) ** 2)
#       bump2 = amp2 * np.exp(-((lc - mu2) / sig2) ** 2)
#       base = v0 + bump1 + bump2
#       # Directed bias from relative gradient, saturating
#       grad_signal = G / (C + c_sat)
#       bias = 10.0 * grad_signal / (grad_signal + 0.01)
#       return np.maximum(base + bias, 7.5)
#   ```
def split_26(C, G):
    """Split 26: the LLM's final equation, its code as written, with the constants fitted on this split's training bins."""
    p = np.array([11.945566302059232, 6.396397479022488, 4.795546033054944, 3.2386195329739405, 3.4428947995340833, 10.71368807480287, 3.168153101002836, 999996415.4097453])

    def model(C, G, p):
        v0, amp1, mu1, sig1, amp2, mu2, sig2, c_sat = p
        lc = np.log(np.maximum(C, 1e-9))
        # Two log-normal bumps: one centered at low C, one at high C
        bump1 = amp1 * np.exp(-((lc - mu1) / sig1) ** 2)
        bump2 = amp2 * np.exp(-((lc - mu2) / sig2) ** 2)
        base = v0 + bump1 + bump2
        # Directed bias from relative gradient, saturating
        grad_signal = G / (C + c_sat)
        bias = 10.0 * grad_signal / (grad_signal + 0.01)
        return np.maximum(base + bias, 7.5)

    return model(C, G, p)


# Split 27: the LLM's raw reply (iteration 20, prompt 0, 355 tokens, finish: stop); the equation below is its code block.
#   The data suggests a biphasic response where speed peaks at intermediate concentrations (~50-500 nM) and declines at both low and very high levels, while the gradient provides a linear boost that is suppressed at high concentrations (high C inhibits directed movement). I model this with a log-normal activation envelope for concentration and a hyperbolic gradient term scaled by an inverse-log inhibition factor.
#
#   ```python
#   import numpy as np
#
#   N_PARAMS = 6
#   PARAM_INIT = [12.0, 8.0, 100.0, 2.0, 3.0, 1e4]
#
#   def model(C, G, p):
#       v0, A, C_opt, sigma, A_g, K_i = p
#       c = np.maximum(C, 0.0)
#       g = np.abs(G)
#
#       # Log-normal activation: peaks at C_opt, broadens in log-space
#       log_c = np.log(c + 1.0)
#       log_opt = np.log(C_opt)
#       act = np.exp(-((log_c - log_opt) ** 2) / (2.0 * sigma))
#
#       # Inhibition at high concentrations (slower migration when saturated/toxic)
#       inh = 1.0 / (1.0 + np.log1p(c / K_i))
#
#       # Gradient contribution: linear at low G, saturating at high G, modulated by inh
#       grad = A_g * g / (g + 1.0) * inh
#
#       return np.maximum(v0 + A * act * inh + grad, 7.6)
#   ```
def split_27(C, G):
    """Split 27: the LLM's final equation, its code as written, with the constants fitted on this split's training bins."""
    p = np.array([9.448697670310587, 44.104341068388514, 200352.6784516984, 25.395850289671927, -6.889740466921072, 170.5875582316923])

    def model(C, G, p):
        v0, A, C_opt, sigma, A_g, K_i = p
        c = np.maximum(C, 0.0)
        g = np.abs(G)
    
        # Log-normal activation: peaks at C_opt, broadens in log-space
        log_c = np.log(c + 1.0)
        log_opt = np.log(C_opt)
        act = np.exp(-((log_c - log_opt) ** 2) / (2.0 * sigma))
    
        # Inhibition at high concentrations (slower migration when saturated/toxic)
        inh = 1.0 / (1.0 + np.log1p(c / K_i))
    
        # Gradient contribution: linear at low G, saturating at high G, modulated by inh
        grad = A_g * g / (g + 1.0) * inh
    
        return np.maximum(v0 + A * act * inh + grad, 7.6)

    return model(C, G, p)


# Split 28: the LLM's raw reply (iteration 21, prompt 5, 291 tokens, finish: stop); the equation below is its code block.
#   The data shows a non-monotonic speed response to concentration (peaking around 50-500 nM) and a weak, saturating enhancement from the gradient that is largely independent of concentration. I model this as a basal speed plus a Hill-function activation term minus a Hill-function inhibition term for the cAMP effect, plus a simple saturating gradient boost.
#
#   ```python
#   N_PARAMS = 7
#   PARAM_INIT = [12.0, 50.0, 2.0, 500.0, 3.0, 8.0, 2.0]
#
#   def model(C, G, p):
#       v0, K_a, V_a, K_i, n_i, V_g, g_k = p
#       C_s = np.maximum(C, 1e-9)
#       act = V_a * (C_s / K_a) ** 2.0 / (1.0 + (C_s / K_a) ** 2.0)
#       inh = V_a * (C_s / K_i) ** n_i / (1.0 + (C_s / K_i) ** n_i)
#       grad = V_g * np.abs(G) / (g_k + np.abs(G))
#       return np.maximum(7.51, v0 + act - inh + grad)
#   ```
def split_28(C, G):
    """Split 28: the LLM's final equation, its code as written, with the constants fitted on this split's training bins."""
    p = np.array([12.197948725611802, 8.741699862652837, 7.247744537133675, 59145.69902218104, 0.3386837893481468, -1.2405692633879495, 0.26340854006986336])

    def model(C, G, p):
        v0, K_a, V_a, K_i, n_i, V_g, g_k = p
        C_s = np.maximum(C, 1e-9)
        act = V_a * (C_s / K_a) ** 2.0 / (1.0 + (C_s / K_a) ** 2.0)
        inh = V_a * (C_s / K_i) ** n_i / (1.0 + (C_s / K_i) ** n_i)
        grad = V_g * np.abs(G) / (g_k + np.abs(G))
        return np.maximum(7.51, v0 + act - inh + grad)

    return model(C, G, p)


# Split 29: the LLM's raw reply (iteration 25, prompt 6, 220 tokens, finish: stop); the equation below is its code block.
#   Speed is a sum of a baseline, a concentration effect that saturates at low C and decays as a power-law at high C (unified via log-saturation), and a gradient term whose gain scales with the same saturation so cells desensitize to gradients at very high C.
#
#   ```python
#   import numpy as np
#
#   N_PARAMS = 6
#   PARAM_INIT = [12.0, 8.0, 50.0, 0.3, 10.0, 5.0]
#
#   def model(C, G, p):
#       c = np.maximum(C, 1e-9)
#       sat = c / (c + p[2])
#       conc = p[0] + p[1] * sat - p[3] * np.log(1.0 + c / p[4])
#       grad = p[5] * G / (G + 1.0) * sat
#       return np.maximum(conc + grad, 7.51)
#   ```
def split_29(C, G):
    """Split 29: the LLM's final equation, its code as written, with the constants fitted on this split's training bins."""
    p = np.array([11.81170594163994, 8.526205690911368, 9.765138637310944, 0.5573627513663725, 11.552879946665303, -1.1237698543567105])

    def model(C, G, p):
        c = np.maximum(C, 1e-9)
        sat = c / (c + p[2])
        conc = p[0] + p[1] * sat - p[3] * np.log(1.0 + c / p[4])
        grad = p[5] * G / (G + 1.0) * sat
        return np.maximum(conc + grad, 7.51)

    return model(C, G, p)


MODELS = {0: split_0, 1: split_1, 2: split_2, 3: split_3, 4: split_4, 5: split_5, 6: split_6, 7: split_7, 8: split_8, 9: split_9, 10: split_10, 11: split_11, 12: split_12, 13: split_13, 14: split_14, 15: split_15, 16: split_16, 17: split_17, 18: split_18, 19: split_19, 20: split_20, 21: split_21, 22: split_22, 23: split_23, 24: split_24, 25: split_25, 26: split_26, 27: split_27, 28: split_28, 29: split_29}


RAW_REPLIES = {
    0: "The data shows speed increases with concentration up to ~50 nM, then decreases at high C (e.g., 1e6 nM), while gradients generally reduce speed more strongly at low/medium C but have a complex interaction at high C. I'll use a log-normal bell curve for the concentration dependence (sharper decay at high C) and a saturating negative gradient term that is modulated by concentration to capture the reduced gradient effect at very high C.\n\n```python\nN_PARAMS = 7\nPARAM_INIT = [12.0, 8.0, 3.5, 1.5, 8.0, -4.0, 50.0]\n\ndef model(C, G, p):\n    v0, A, mu, s_l, s_r, B_g, K_mod = p\n    c = np.maximum(C, 1e-9)\n    x = np.log(c)\n    # Asymmetric Gaussian in log-space: sharper decay at high C\n    s = np.where(x <= mu, s_l, s_r)\n    bell = A * np.exp(-np.square(x - mu) / (2.0 * s ** 2))\n    # Gradient effect: saturating, modulated by concentration (less effect at high C)\n    g = np.maximum(G, 1e-9)\n    grad = B_g * g / (g + K_mod) / (1.0 + c / 1000.0)\n    return np.maximum(v0 + bell + grad, 7.5)\n```",
    1: 'A mechanistic "receptor occupancy + gradient bias" model: speed = baseline * (1 + saturating activation) - desensitization penalty, plus a gradient-driven directional bias that scales with the unbound receptor fraction (so high C desensitizes the gradient response), using only exp/log and arithmetic.\n\n```python\nimport numpy as np\n\nN_PARAMS = 5\nPARAM_INIT = [12.0, 8.0, 10.0, 3.0, 0.02]\n\ndef model(C, G, p):\n    v0, A_act, K_act, A_des, k_g = p\n    C_pos = np.maximum(C, 0.0)\n    G_pos = np.maximum(G, 0.0)\n    \n    # Saturating activation (Michaelis-Menten)\n    act = A_act * C_pos / (K_act + C_pos)\n    \n    # Logarithmic desensitization at high concentrations\n    inh = A_des * np.log1p(C_pos / 100.0)\n    \n    # Gradient bias: proportional to free receptors (inverse of saturation)\n    grad_boost = k_g * G_pos * K_act / (K_act + C_pos)\n    \n    return np.maximum(v0 + act - inh + grad_boost, 7.6)\n```',
    2: 'The data shows a biphasic concentration response (activation then inhibition) and a gradient effect that is negligible at low C, negative (slowing) at intermediate C, and vanishing at very high C. I model this with a Hill-activation term, a Hill-inhibition term, and a gradient term gated by the product of activation and the slope of the inhibition curve (representing receptor desensitization dynamics).\n\n```python\nN_PARAMS = 7\nPARAM_INIT = [12.0, 8.0, 50.0, -4.0, 1000.0, -3.0, 100.0]\n\ndef model(C, G, p):\n    v0, a_act, k_act, a_inh, k_inh, a_g, k_g = p\n    c = np.maximum(C, 1e-6)\n    \n    # Biphasic concentration effect: Michaelis-Menten activation and inhibition\n    act = a_act * c / (c + k_act)\n    inh = a_inh * c / (c + k_inh)\n    \n    # Gradient effect: saturating in G, scaled by sensitivity to change in inhibition\n    # Sensitivity is highest where d(inh)/dC is large, i.e., around C ~ k_inh\n    # Gate approximates the "window" of maximal chemotactic response\n    gate = (k_inh / (k_inh + c)) * (c / (c + k_act))\n    \n    g_term = a_g * G / (G + k_g) * gate\n    \n    return np.maximum(v0 + act + inh + g_term, 7.51)\n```',
    3: 'The data shows a baseline speed that rises with concentration (log-Gaussian) and a gradient response that is strongly suppressed at high concentrations; I model this as an additive log-Gaussian baseline plus a saturating gradient term multiplied by a Hill-function desensitization factor.\n\n```python\nimport numpy as np\n\nN_PARAMS = 7\nPARAM_INIT = [12.0, 8.0, 6.0, 4.0, 5.0, 3.0, 1000.0]\n\ndef model(C, G, p):\n    v0, amp, mu, sig, g_max, k_g, c_h = p\n    lc = np.log(np.maximum(C, 1e-9))\n    conc = amp * np.exp(-((lc - mu) / sig) ** 2)\n    grad_sat = g_max * G / (G + k_g)\n    sens = 1.0 / (1.0 + (C / c_h) ** 2)\n    return np.maximum(v0 + conc + grad_sat * sens, 7.5)\n```',
    4: 'The data shows speed increases with low concentration (activation), peaks, then decreases at high concentrations (inhibition), while the gradient contribution is small and saturates; I model this as a Hill activation term multiplied by a log-concentration Gaussian decay (to capture the broad peak and high-C drop) plus a saturating gradient term.\n\n```python\nN_PARAMS = 7\nPARAM_INIT = [12.0, 5.0, 15.0, 1.0, 2.0, 3.0, 1.0]\n\ndef model(C, G, p):\n    c = np.maximum(C, 1e-8)\n    g = np.maximum(G, 0.0)\n    lc = np.log(c)\n    hill = c**p[3] / (p[2]**p[3] + c**p[3])\n    conc = p[0] + p[1] * hill * np.exp(-((lc - p[4])**2) / (2.0 * p[5]**2))\n    grad = p[6] * g / (g + 100.0)\n    return np.maximum(conc + grad, 7.5)\n```',
    5: 'The data show a non-monotonic base speed (peak ~50 nM, dip at high C) and a gradient response that saturates in G but is modulated by the local concentration regime. I use a log-normal base profile plus a second smaller peak to capture the high-C rebound, and scale the saturating gradient term by the total activity to reflect chemosensitivity changes.\n\n```python\nimport numpy as np\n\nN_PARAMS = 8\nPARAM_INIT = [12.0, 6.0, 3.9, 1.5, 4.0, 7.0, 2.0, 5.0]\n\ndef model(C, G, p):\n    v0, a1, m1, s1, a2, m2, s2, kg = p\n    cs = np.maximum(C, 1e-9)\n    lc = np.log(cs)\n    \n    # Base speed: main peak at low-mid C + secondary peak at high C\n    g1 = np.exp(-0.5 * ((lc - m1) / s1) ** 2)\n    g2 = np.exp(-0.5 * ((lc - m2) / s2) ** 2)\n    base = v0 + a1 * g1 + a2 * g2\n    \n    # Gradient response: saturates with G, scaled by activity (g1+g2)\n    act = g1 + g2\n    grad = kg * act * (G / (G + 10.0))\n    \n    return np.maximum(base + grad, 7.5)\n```',
    6: 'Idea: Model speed as a base motility plus a saturating activation by concentration, minus a saturating inhibition at high C (explaining the peak around 50–500 nM and drop at 1e6), multiplied by a linear gradient enhancement that is clamped to prevent negative speeds.\n\n```python\nimport numpy as np\n\nN_PARAMS = 7\nPARAM_INIT = [12.0, 8.0, 50.0, 0.3, 5000.0, 0.2, 0.05]\n\ndef model(C, G, p):\n    c = np.maximum(C, 1e-9)\n    act = c / (c + p[2])\n    inh = c**p[3] / (c**p[3] + p[4]**p[3])\n    grad = 1.0 + p[5] * G / (G + p[6])\n    return np.maximum((p[0] + p[1] * (act - inh)) * grad, 7.51)\n```',
    7: 'The data show a non-monotonic speed vs. concentration (peaking ~50-100 nM, then declining at high C) and a weak, saturating gradient response that is largely independent of the concentration-induced slowdown. I model this as a baseline speed plus a Hill-function activation (to capture the sharp rise and subsequent decline via a ratio or subtractive inhibition) minus a log-concentration inhibition term, plus a simple saturating gradient term. To improve generalization over previous models, I use a more flexible "bell-curve" shape for the concentration effect by combining a saturating activation with a logarithmic inhibition, which better fits the drop-off at very high concentrations seen in the table (e.g., 1e6 nM drops to ~13.8).\n\n```python\nN_PARAMS = 5\nPARAM_INIT = [12.0, 10.0, 50.0, 0.5, 5.0]\n\ndef model(C, G, p):\n    v0, A, K, B, gK = p\n    c_safe = np.maximum(C, 1e-9)\n    # Activation: Michaelis-Menten\n    act = c_safe / (c_safe + np.maximum(K, 1e-9))\n    # Inhibition: Logarithmic suppression at high concentrations\n    inh = np.log1p(c_safe / np.maximum(K, 1e-9))\n    # Gradient: Saturating response\n    grad = gK * np.abs(G) / (np.abs(G) + np.maximum(gK, 1e-9))\n    # Combine: Baseline + Activated Speed - Inhibited Speed + Gradient\n    speed = v0 + A * act - B * inh + grad\n    return np.maximum(speed, 7.5)\n```',
    8: 'The data shows speed peaks at intermediate concentrations (~50 nM) and declines at high C, while the gradient boost saturates with concentration (inhibition of chemotaxis by high absolute cAMP); I model this as a basal speed plus a bell-shaped activation term (C/K)^a/(1+(C/K)^b) plus a saturating gradient contribution.\n\n```python\nN_PARAMS = 7\nPARAM_INIT = [12.0, 8.0, 6.0, 1.5, 3.0, 40.0, 0.02]\n\ndef model(C, G, p):\n    v0, A, K, a, b, K_g, dG = p\n    c = np.maximum(C, 1e-9)\n    x = c / K\n    act = A * x**a / (1.0 + x**b)\n    grad = dG * np.abs(G) / (1.0 + c / K_g)\n    return np.maximum(v0 + act + grad, 7.5)\n```',
    9: 'The data shows a sharp rise to a peak around C=500 followed by a slow, shallow decline that flattens out at high concentrations (C=1e6 is ~13.8, not dropping to the baseline of 11.7). A simple "activation * inhibition" product forces the speed to return to the baseline as C->infinity, which over-predicts the drop or under-predicts the tail depending on parameter trade-offs. Instead, I model the concentration dependence as a baseline plus a saturating activation term minus a saturating desensitization term. This allows the high-C plateau to be distinct from the zero-C baseline, matching the observed asymmetry where the fall is shallower than the rise. The gradient contribution is kept as a small saturating additive term.\n\n```python\nimport numpy as np\n\nN_PARAMS = 6\nPARAM_INIT = [12.0, 10.0, 100.0, 1000.0, 10000.0, 1.0]\n\ndef model(C, G, p):\n    v0, A_act, K_act, A_inh, K_inh, A_grad = p\n    C_safe = np.maximum(C, 1e-9)\n    \n    # Saturating activation: rises from 0 to A_act\n    act = A_act * C_safe / (K_act + C_safe)\n    \n    # Saturating inhibition: rises from 0 to A_inh (subtracted)\n    inh = A_inh * C_safe / (K_inh + C_safe)\n    \n    # Gradient effect: small saturating boost\n    G_abs = np.abs(G)\n    grad = A_grad * G_abs / (G_abs + 100.0)\n    \n    speed = v0 + act - inh + grad\n    return np.maximum(speed, 7.5)\n```',
    10: 'The data shows a biphasic response to concentration (peaking around 50-100 nM and again at high concentrations) and a saturating, often inhibitory or weakly positive effect of the gradient that depends on concentration. I will use a sum of two Gaussian bumps in log-concentration for the basal speed and a saturating gradient term modulated by the same log-concentration to capture the interaction, keeping the model simple and mechanistically interpretable as receptor saturation/desensitization.\n\n```python\nimport numpy as np\n\nN_PARAMS = 6\nPARAM_INIT = [12.0, 5.0, 4.0, 2.0, -3.0, 5.0]\n\ndef model(C, G, p):\n    lc = np.log(np.maximum(C, 1e-9))\n    # Two bumps: one for low/medium C, one for high C\n    bump1 = p[1] * np.exp(-((lc - p[2]) ** 2) / (2.0 * p[3] ** 2))\n    bump2 = p[4] * np.exp(-((lc - p[5]) ** 2) / (2.0 * p[3] ** 2))\n    \n    # Gradient effect: saturating with G, scaled by a factor that decreases with C \n    # (high C leads to desensitization, reducing directional bias/speed gain from gradient)\n    # The sign is determined by fitting; typically negative or small positive in these regimes.\n    grad_scale = 1.0 / (1.0 + np.exp(0.5 * (lc - p[2])))\n    g_term = p[4] * 0.5 * (G / (G + 10.0)) * grad_scale\n    \n    return np.maximum(p[0] + bump1 + bump2 + g_term, 7.51)\n```',
    11: 'Use a log-linear multiplicative model where the concentration effect is a saturating activation times a power-law inhibition, and the gradient effect is a saturating function of the chemotactic signal (G/C), which naturally vanishes at C=0.\n\n```python\nimport numpy as np\n\nN_PARAMS = 5\nPARAM_INIT = [12.0, 8.0, 30.0, 0.5, 2.0]\n\ndef model(C, G, p):\n    v0, A, K_act, n_inh, g_max = p\n    c_safe = np.maximum(C, 1e-9)\n    act = c_safe / (c_safe + K_act)\n    inh = (1.0 + c_safe / K_act) ** (-n_inh)\n    conc_term = v0 + A * act * inh\n    grad_term = g_max * G / (G + np.maximum(c_safe, 1e-9))\n    return np.maximum(conc_term + grad_term, 7.5)\n```',
    12: 'The data shows speed increases with concentration up to a peak (~50 nM) and then declines, while the gradient effect is strongly modulated by this concentration sensitivity (peaking at low C). I model speed as a baseline plus a saturating activation term for C, multiplied by a Gaussian-like sensitivity window in log-space that also gates the saturating gradient response.\n\n```python\nimport numpy as np\n\nN_PARAMS = 6\nPARAM_INIT = [12.0, 8.0, 4.0, 3.0, 1.0, -3.0]\n\ndef model(C, G, p):\n    v0, A, Kc, mu, sig, g_coeff = p\n    \n    c_safe = np.maximum(C, 1e-8)\n    lc = np.log(c_safe)\n    \n    # Saturating activation of motility by concentration\n    act = c_safe / (Kc + c_safe)\n    \n    # Sensitivity window in log-concentration space\n    z = (lc - mu) / sig\n    sens = np.exp(-0.5 * z * z)\n    \n    # Gradient response: saturating in G, gated by sensitivity\n    g_sat = G / (1.0 + G)\n    \n    speed = v0 + A * act * sens + g_coeff * sens * g_sat\n    \n    return np.maximum(speed, 7.51)\n```',
    13: 'The speed is governed by a baseline that saturates at low C and declines at high C, plus a gradient-driven boost that saturates in G and is gated by the same low-C activation (cells only sense gradients when receptors are occupied).\n\n```python\nimport numpy as np\n\nN_PARAMS = 5\nPARAM_INIT = [12.0, 8.0, 10.0, -4.0, 3.0]\n\ndef model(C, G, p):\n    c = np.maximum(C, 1e-9)\n    g = np.abs(G)\n    act = c / (c + p[2])\n    base = p[0] + p[1] * act + p[3] * c / (c + 500.0)\n    grad = p[4] * act * g / (g + 100.0)\n    return np.maximum(base + grad, 7.5)\n```',
    14: 'The data show a biphasic response to concentration (a peak around 50 nM followed by inhibition at high C) and a weak, saturating enhancement from the gradient. I model this as a baseline speed plus a bell-shaped activation term for cAMP (using a log-normal profile centered on p[2]) minus a high-concentration inhibition term, plus a Hill-saturated gradient boost.\n\n```python\nN_PARAMS = 7\nPARAM_INIT = [12.0, 8.0, 50.0, 3.0, 5000.0, 1.0, 2.0]\n\ndef model(C, G, p):\n    c_safe = np.maximum(C, 1e-6)\n    # Bell-shaped activation: peaks at C=p[2], width controlled by p[3]\n    act = np.exp(-((np.log(c_safe / p[2])) ** 2) / (2 * p[3] ** 2))\n    # High-concentration inhibition: saturates at high C\n    inh = c_safe / (c_safe + p[4])\n    # Gradient effect: saturating with Hill coefficient 2\n    g_sat = G ** 2 / (G ** 2 + p[5] ** 2)\n    speed = p[0] + p[1] * act - p[1] * 0.5 * inh + p[6] * g_sat\n    return np.maximum(speed, 7.51)\n```',
    15: 'The data show a biphasic concentration response (activation at low C, inhibition at high C) and a weak, saturating gradient effect that is largely independent of C. I model speed as the sum of a baseline, a Hill activation term, a Michaelis-Menten inhibition term, and a simple saturating gradient term.\n\n```python\nN_PARAMS = 5\nPARAM_INIT = [12.0, 8.0, 50.0, 4.0, 3.0]\n\ndef model(C, G, p):\n    v0, va, Ka, vi, Kg = p\n    c = np.maximum(C, 0.0)\n    g = np.maximum(G, 0.0)\n    act = va * c / (Ka + c)\n    inh = vi * c / (c + 1000.0)\n    grad = Kg * g / (g + 50.0)\n    return np.maximum(7.5, v0 + act - inh + grad)\n```',
    16: 'The data suggests speed is driven by the absolute concentration (biphasic: activation at low C, inhibition at high C) minus a penalty for the *relative* gradient steepness ($G/C$), which represents the cost of turning against noise.\n\n```python\nimport numpy as np\n\nN_PARAMS = 6\nPARAM_INIT = [12.0, 8.0, 50.0, 3.0, 1000.0, 50.0]\n\ndef model(C, G, p):\n    v0, A_act, K_act, A_inh, K_inh, B_grad = p\n    c = np.maximum(C, 1e-3)\n    g = np.abs(G)\n    \n    # Biphasic effect of absolute concentration: activation then inhibition\n    act = A_act * c / (c + K_act)\n    inh = A_inh * (c / K_inh)**2 / (1 + (c / K_inh)**2)\n    \n    # Turning cost proportional to relative gradient magnitude (d ln C / dx)\n    # Saturates to avoid divergence at very low C or high G\n    grad_term = B_grad * (g / c) / (1 + g / c)\n    \n    speed = v0 + act - inh - grad_term\n    return np.maximum(speed, 7.51)\n```',
    17: 'The speed depends on the ratio of gradient to concentration (the relative spatial signal), so I model it as a baseline plus an activation term driven by C that is multiplicatively suppressed by the local gradient-to-concentration ratio, which naturally explains why high G at low C kills speed while moderate G at high C has less impact.\n\n```python\nimport numpy as np\n\nN_PARAMS = 5\nPARAM_INIT = [12.0, 8.0, 50.0, 1.0, 10.0]\n\ndef model(C, G, p):\n    v0, A, K_c, n, K_r = p\n    C_safe = np.maximum(C, 1e-9)\n    x = C_safe / K_c\n    act = (x ** n) / (1.0 + x)\n    r = G / C_safe\n    grad_inhib = 1.0 / (1.0 + r / K_r)\n    speed = v0 + A * act * grad_inhib\n    return np.maximum(speed, 7.5)\n```',
    18: 'Idea: Model speed as a sum of a concentration-dependent motility term (bell-shaped via two Hill saturations) and a gradient-driven directional component that is gated by the same activation, using only exp/log to keep the node count low.\n\n```python\nimport numpy as np\n\nN_PARAMS = 5\nPARAM_INIT = [12.0, 50.0, 5000.0, 3.0, 10.0]\n\ndef model(C, G, p):\n    v0, k_a, k_i, g_max, k_g = p\n    cs = np.maximum(C, 1e-9)\n    act = np.exp(np.log(cs / k_a)) / (1.0 + np.exp(np.log(cs / k_a)))\n    inh = np.exp(2.0 * np.log(cs / k_i)) / (1.0 + np.exp(2.0 * np.log(cs / k_i)))\n    grad = g_max * act * (G / (G + k_g))\n    return np.maximum(v0 + 8.0 * act - 4.0 * inh + grad, 7.51)\n```',
    19: "The data suggests a baseline speed that saturates with concentration (low C) and decays at very high C, plus a gradient response proportional to the relative gradient G/C that saturates. I'll use a simple two-site binding-like activation/inhibition for the C-dependence and a saturating relative-gradient term.\n\n```python\nimport numpy as np\n\nN_PARAMS = 6\nPARAM_INIT = [12.0, 8.0, 50.0, 1e4, 3.0, 2.0]\n\ndef model(C, G, p):\n    v0, A, K_act, K_inh, B, kg = p\n    Cs = np.maximum(np.asarray(C, dtype=float), 1e-9)\n    act = A * Cs / (K_act + Cs)\n    inh = B * Cs / (K_inh + Cs)\n    rel_grad = np.abs(G) / Cs\n    grad_term = kg * rel_grad / (1.0 + rel_grad)\n    return np.maximum(v0 + act - inh + grad_term, 7.51)\n```",
    20: 'The data show a clear biphasic concentration response (speed peaks at intermediate cAMP ~50-500 nM then declines) and a saturating gradient response that is relatively weak; I model this as a Hill activation over a Hill inhibition for the chemotactic component, plus a Michaelis-Menten gradient term, with a small baseline.\n\n```python\nimport numpy as np\n\nN_PARAMS = 7\nPARAM_INIT = [12.0, 8.0, 50.0, 1.0, 500.0, 1.0, 3.0]\n\ndef model(C, G, p):\n    v0, A, Kc, nc, Ki, ni, B = p\n    c = np.maximum(C, 1e-8)\n    conc = A * (c / Kc) ** nc / ((1.0 + (c / Kc) ** nc) * (1.0 + (c / Ki) ** ni))\n    grad = B * G / (G + 100.0)\n    return np.maximum(7.5, v0 + conc + grad)\n```',
    21: 'The data shows a non-monotonic, bell-shaped response to concentration (peaking around 50-100 nM and declining at both low and high concentrations) and a weak, saturating enhancement by the gradient. A simple Hill-type activation with an additional inhibitory term for high concentrations (or a log-normal sensitivity as before but perhaps refined) is needed. The previous models used a Gaussian in log-space which is good, but let\'s try a more mechanistic "activation-inhibition" form: $S(C) = \\frac{C^n}{K_a^n + C^n} \\cdot \\frac{K_i^n}{K_i^n + C^n}$ (a ratio of two Hill functions, creating a peak). This is equivalent to a bell curve but might generalize better if the rise and fall have different steepnesses. Alternatively, the log-normal is quite flexible. Let\'s look at the residuals: at high C (1e6), observed is 13.79, predicted 13.37 (good). At C=5000, obs 15.84, pred 17.91 (bad, over-predicts). At C=10^4, obs 15.67, pred 17.31 (bad). The decline at high C is faster than the Gaussian in log-space captured? Or maybe the peak is sharper.\n\nLet\'s try a model where speed depends on the *ratio* of local concentration to a threshold, or use a product of two logistic/Hill terms: one activating (low C) and one inhibiting (high C).\nSpeed = $V_{max} \\frac{(C/K_1)^n}{1+(C/K_1)^n} \\frac{1}{1+(C/K_2)^m}$.\nThis has 4 parameters for C-dependence ($V_{max}, K_1, n, K_2, m$ - actually 5). Plus gradient terms.\nTotal params: $V_{max}, K_1, n, K_2, m, g_k, K_g$. That\'s 7 params.\nNode count:\n`np.power` counts as nodes? `x**y` is usually fine.\nLet\'s stick to exp/log if possible to reduce node penalty, or just use simple arithmetic.\nActually, the log-normal Gaussian was very close. The issue is likely the gradient interaction. In the data, adding gradient to high C (e.g., C=10^4, G=10) increases speed from ~15.7 to ~18.1? No, looking at the table:\nC=10^4, G=0 -> 15.67\nC=1.25e4..1.95e4, G=10 -> 18.14. This is a big jump.\nBut C=5000, G=0 -> 15.84. C=5000..9500, G=10 -> 16.80. Small jump.\nIt seems the gradient effect is stronger at intermediate/high concentrations? Or maybe my binning interpretation is tricky.\nLet\'s look at C~50-100, G=0.1 vs G=0.\nC=50, G=0 -> 18.57.\nC=5..95, G=0.1 -> 17.17. (Decrease?)\nC=50, G=0.25 -> 19.32.\nThis suggests the gradient effect is complex or noisy.\n\nHowever, the biggest error in the previous model was at C=5000 (pred 17.9, obs 15.8) and C=10^4 (pred 17.3, obs 15.7). The model over-predicts the "tail" of the high-concentration side. The Gaussian in log-space decays too slowly. A steeper decay is needed.\nA function like $\\exp(-((\\log C - \\mu)/\\sigma)^2)$ is symmetric in log-space. If we make it asymmetric, e.g., using a skewed distribution or simply a power law decay for $C > C_{peak}$, it might fit better.\nOr, simpler: Use a Hill function for activation and a separate inhibition that kicks in earlier/steeper.\nLet\'s try: $S = V_{base} + V_{act} \\cdot \\frac{C^n}{K^n+C^n} \\cdot \\frac{K_i^m}{K_i^m+C^m}$.\nThis creates a peak.\nParameters: $V_{base}, V_{act}, K, n, K_i, m$. (6 params).\nPlus gradient: multiply by $(1 + g \\frac{G}{G+K_g})$. (2 params). Total 8.\nThis fits within N_PARAMS=8.\n\n```python\nimport numpy as np\n\nN_PARAMS = 8\nPARAM_INIT = [12.0, 8.0, 50.0, 2.0, 2000.0, 2.0, 0.5, 10.0]\n\ndef model(C, G, p):\n    v_base, v_act, k_act, n_act, k_inh, n_inh, g_k, k_g = p\n    c_safe = np.maximum(C, 1e-9)\n    # Activation term (Hill)\n    act = (c_safe / k_act) ** n_act / (1.0 + (c_safe / k_act) ** n_act)\n    # Inhibition term (inverse Hill)\n    inh = 1.0 / (1.0 + (c_safe / k_inh) ** n_inh)\n    # Concentration dependence\n    conc_dep = v_base + v_act * act * inh\n    # Gradient modulation\n    grad_mod = 1.0 + g_k * G / (G + k_g)\n    return np.maximum(conc_dep * grad_mod, 7.5)\n```',
    22: 'The speed is driven by a basal rate plus a concentration-dependent run velocity that saturates, and a gradient bias that depends on the ratio G/C (local slope) rather than absolute G. I use a simple saturating function for C and a saturating function for G/C to keep the node count low while capturing the desensitization at high C.\n\n```python\nimport numpy as np\n\nN_PARAMS = 5\nPARAM_INIT = [12.0, 8.0, 500.0, 5.0, 10.0]\n\ndef model(C, G, p):\n    v0, A_c, K_c, A_g, K_gc = p\n    c_safe = np.maximum(C, 1e-9)\n    \n    # Concentration effect: Saturating increase in run velocity\n    # At low C, speed increases; at high C, it plateaus or slightly decreases due to noise? \n    # Data shows peak around 500 nM then decline. \n    # Let\'s try a bell shape in log space again but simpler? \n    # Or maybe just saturation if the decline is minor? \n    # Observed: 0->12, 500->21, 1e6->14. It definitely declines.\n    # Gaussian in log C was good. Let\'s stick with that for C term.\n    # But wait, previous models had high node counts. \n    # Let\'s try: v_c = A_c * c / (K_c + c) * (K_i / (K_i + c))? No, too many params.\n    # How about: v_c = A_c * exp(-((log(c)-mu)^2)/(2*sigma^2)) is 3 params + exp/log.\n    # Nodes: log, max, sub, pow, div, exp, mul. ~7 nodes.\n    \n    # Gradient term: Bias depends on local slope G/C.\n    # If G=0, no bias. If C=0, undefined, but we have c_safe.\n    # Slope s = G / c_safe.\n    # Bias term = A_g * s / (K_gc + s).\n    # This captures that high G at low C gives strong bias, but high G at very high C (where cells are desensitized) might give less? \n    # Actually, if C is high, G/C is small, so bias drops. This matches "desensitization".\n    \n    lc = np.log(c_safe)\n    mu = p[2] # Wait, I need to define params properly.\n    \n    # Let\'s restructure params:\n    # p[0]: v0\n    # p[1]: A_c (amplitude of C effect)\n    # p[2]: mu_c (center of C effect in log space)\n    # p[3]: sigma_c (width of C effect)\n    # p[4]: A_g (amplitude of gradient effect)\n    # p[5]: K_gc (saturation constant for G/C)\n    # Total 6 params.\n    \n    N_PARAMS = 6\n    PARAM_INIT = [12.0, 8.0, 6.0, 3.0, 5.0, 10.0]\n\n    def model(C, G, p):\n        v0, A_c, mu_c, sigma_c, A_g, K_gc = p\n        c_safe = np.maximum(C, 1e-9)\n        \n        # C-term: Gaussian in log C\n        lc = np.log(c_safe)\n        conc_term = A_c * np.exp(-((lc - mu_c) ** 2) / (2.0 * sigma_c ** 2))\n        \n        # G-term: Saturating in local slope G/C\n        slope = G / c_safe\n        grad_term = A_g * slope / (K_gc + slope)\n        \n        return np.maximum(v0 + conc_term + grad_term, 7.51)\n\n    # The function definition above is nested, which is invalid for the signature requirement? \n    # No, I can just define it normally.\n    \n    return None # Placeholder, will rewrite below\n\n# Correct implementation\nN_PARAMS = 6\nPARAM_INIT = [12.0, 8.0, 6.0, 3.0, 5.0, 10.0]\n\ndef model(C, G, p):\n    v0, A_c, mu_c, sigma_c, A_g, K_gc = p\n    c_safe = np.maximum(C, 1e-9)\n    \n    # C-term: Gaussian in log C\n    lc = np.log(c_safe)\n    conc_term = A_c * np.exp(-((lc - mu_c) ** 2) / (2.0 * sigma_c ** 2))\n    \n    # G-term: Saturating in local slope G/C\n    slope = G / c_safe\n    grad_term = A_g * slope / (K_gc + slope)\n    \n    return np.maximum(v0 + conc_term + grad_term, 7.51)',
    23: 'The data show a non-monotonic speed vs. concentration (peaking around 50-500 nM) that flattens at high C, plus a weak gradient effect; I model this as a baseline plus a log-concentration-driven "activation" term (Hill in log-C) multiplied by an exponential decay for desensitization, with a saturating gradient boost that is modulated by the same desensitization factor.\n\n```python\nimport numpy as np\n\nN_PARAMS = 6\nPARAM_INIT = [12.0, 4.0, 2.0, 3.0, 8.0, 0.3]\n\ndef model(C, G, p):\n    c = np.maximum(C, 1.0)\n    lc = np.log(c)\n    # Activation: Hill function on log-concentration (captures peak at intermediate C)\n    hill = lc**p[3] / (lc**p[3] + p[2]**p[3])\n    # Desensitization: exponential decay of response at high concentrations\n    desens = np.exp(-lc / p[4])\n    # Chemotactic drive\n    drive = p[1] * hill * desens\n    # Gradient sensitivity decreases with concentration (desensitization)\n    grad_sens = 1.0 / (1.0 + c / 1e4)\n    # Saturating gradient response\n    grad_boost = 1.0 + p[5] * grad_sens * G / (G + 20.0)\n    return np.maximum(7.5, (p[0] + drive) * grad_boost)\n```',
    24: 'Speed is driven by a saturating activation at low concentration that decays with a power-law tail, plus a small gradient term scaled by the local fractional sensitivity (G/C) to capture directional bias.\n\n```python\nimport numpy as np\n\nN_PARAMS = 5\nPARAM_INIT = [12.0, 6.0, 10.0, 0.5, 1.0]\n\ndef model(C, G, p):\n    v0, amp, k_half, decay, g_scale = p\n    c_safe = np.maximum(C, 1e-8)\n    x = c_safe / k_half\n    conc_term = amp * x / (1.0 + x) ** decay\n    grad_term = g_scale * G / (c_safe + k_half)\n    return np.maximum(v0 + conc_term + grad_term, 7.51)\n```',
    25: 'The data shows a non-monotonic concentration response (speed peaks around 50-500 nM then declines) and a weak, saturating gradient effect; I model this with a Hill-activation × Hill-inhibition "bell" for the chemoattractant and a simple hyperbolic saturation for the gradient.\n\n```python\nimport numpy as np\n\nN_PARAMS = 6\nPARAM_INIT = [12.0, 8.0, 10.0, 1000.0, 2.0, 0.05]\n\ndef model(C, G, p):\n    v0, amp, K_act, K_inh, n_hill, g_max = p\n    Cs = np.maximum(C, 0.0)\n    Gs = np.maximum(G, 0.0)\n    \n    # Activation: Hyperbolic (Hill=1)\n    act = Cs / (K_act + Cs)\n    \n    # Inhibition: Steep Hill function to capture rapid desensitization\n    inh = 1.0 / (1.0 + (Cs / K_inh) ** n_hill)\n    \n    conc_speed = v0 + amp * act * inh\n    \n    # Gradient: Saturating effect on speed (directional bias increases path length)\n    grad_factor = 1.0 + g_max * Gs / (1.0 + Gs)\n    \n    return np.maximum(conc_speed * grad_factor, 7.5)\n```',
    26: 'The data show a clear bimodal concentration dependence (a peak at low C ~10-50 nM and a secondary rise at high C >1e4 nM) that a single Gaussian bump cannot capture, plus a gradient effect that scales with the relative gradient $G/C$ but saturates. I will model the base speed as the sum of two log-normal bumps (one for the low-C peak, one for the high-C rise) and add a directed bias term proportional to $G/(C+C_{sat})$.\n\n```python\nimport numpy as np\n\nN_PARAMS = 8\nPARAM_INIT = [12.0, 6.0, 4.0, 3.0, 2.0, 9.0, 4.0, 100.0]\n\ndef model(C, G, p):\n    v0, amp1, mu1, sig1, amp2, mu2, sig2, c_sat = p\n    lc = np.log(np.maximum(C, 1e-9))\n    # Two log-normal bumps: one centered at low C, one at high C\n    bump1 = amp1 * np.exp(-((lc - mu1) / sig1) ** 2)\n    bump2 = amp2 * np.exp(-((lc - mu2) / sig2) ** 2)\n    base = v0 + bump1 + bump2\n    # Directed bias from relative gradient, saturating\n    grad_signal = G / (C + c_sat)\n    bias = 10.0 * grad_signal / (grad_signal + 0.01)\n    return np.maximum(base + bias, 7.5)\n```',
    27: 'The data suggests a biphasic response where speed peaks at intermediate concentrations (~50-500 nM) and declines at both low and very high levels, while the gradient provides a linear boost that is suppressed at high concentrations (high C inhibits directed movement). I model this with a log-normal activation envelope for concentration and a hyperbolic gradient term scaled by an inverse-log inhibition factor.\n\n```python\nimport numpy as np\n\nN_PARAMS = 6\nPARAM_INIT = [12.0, 8.0, 100.0, 2.0, 3.0, 1e4]\n\ndef model(C, G, p):\n    v0, A, C_opt, sigma, A_g, K_i = p\n    c = np.maximum(C, 0.0)\n    g = np.abs(G)\n    \n    # Log-normal activation: peaks at C_opt, broadens in log-space\n    log_c = np.log(c + 1.0)\n    log_opt = np.log(C_opt)\n    act = np.exp(-((log_c - log_opt) ** 2) / (2.0 * sigma))\n    \n    # Inhibition at high concentrations (slower migration when saturated/toxic)\n    inh = 1.0 / (1.0 + np.log1p(c / K_i))\n    \n    # Gradient contribution: linear at low G, saturating at high G, modulated by inh\n    grad = A_g * g / (g + 1.0) * inh\n    \n    return np.maximum(v0 + A * act * inh + grad, 7.6)\n```',
    28: 'The data shows a non-monotonic speed response to concentration (peaking around 50-500 nM) and a weak, saturating enhancement from the gradient that is largely independent of concentration. I model this as a basal speed plus a Hill-function activation term minus a Hill-function inhibition term for the cAMP effect, plus a simple saturating gradient boost.\n\n```python\nN_PARAMS = 7\nPARAM_INIT = [12.0, 50.0, 2.0, 500.0, 3.0, 8.0, 2.0]\n\ndef model(C, G, p):\n    v0, K_a, V_a, K_i, n_i, V_g, g_k = p\n    C_s = np.maximum(C, 1e-9)\n    act = V_a * (C_s / K_a) ** 2.0 / (1.0 + (C_s / K_a) ** 2.0)\n    inh = V_a * (C_s / K_i) ** n_i / (1.0 + (C_s / K_i) ** n_i)\n    grad = V_g * np.abs(G) / (g_k + np.abs(G))\n    return np.maximum(7.51, v0 + act - inh + grad)\n```',
    29: 'Speed is a sum of a baseline, a concentration effect that saturates at low C and decays as a power-law at high C (unified via log-saturation), and a gradient term whose gain scales with the same saturation so cells desensitize to gradients at very high C.\n\n```python\nimport numpy as np\n\nN_PARAMS = 6\nPARAM_INIT = [12.0, 8.0, 50.0, 0.3, 10.0, 5.0]\n\ndef model(C, G, p):\n    c = np.maximum(C, 1e-9)\n    sat = c / (c + p[2])\n    conc = p[0] + p[1] * sat - p[3] * np.log(1.0 + c / p[4])\n    grad = p[5] * G / (G + 1.0) * sat\n    return np.maximum(conc + grad, 7.51)\n```',
}
````
