## Supplemental file 1 for "Understanding chemotaxis through AI-guided equation discovery from quantitative experimental data": S20_llm_speed_complexity_penalty_x0_1.py

````
"""S20 Table as Python: LLM equations for speed, complexity penalty ×0.1.

split_<r>(C, G) gives the predicted speed (µm/min) of split r (30 splits: 0-29); C is the concentration in nM, G the
gradient in nM/um, both NumPy arrays (or numbers). Each function holds the program exactly as it was written,
called with its fitted constants p.

Above each split_<r>() is the LLM's raw reply that proposed it, as a comment; RAW_REPLIES at the end
holds the same replies as strings (None for a seed program).
"""
import math

import numpy as np


# Split 0: the LLM's raw reply (iteration 27, prompt 0, 278 tokens, finish: stop); the equation below is its code block.
#   Idea: The data show a non-monotonic response to concentration (peak ~50-500 nM, drop at high C) and a saturating boost from the gradient that is most effective at intermediate concentrations. I model this as a base speed plus a Hill-function activation term multiplied by a Hill-function inhibition term, all scaled by a saturating gradient factor.
#
#   ```python
#   import numpy as np
#
#   N_PARAMS = 7
#   PARAM_INIT = [12.0, 8.0, 50.0, 2.0, 500.0, 2.0, 1.0]
#
#   def model(C, G, p):
#       c_safe = np.maximum(C, 1e-9)
#       act = c_safe**p[3] / (c_safe**p[3] + p[2]**p[3])
#       inh = c_safe**p[5] / (c_safe**p[5] + p[4]**p[5])
#       grad_sat = 1.0 + p[6] * G / (G + 1.0)
#       return np.maximum(p[0] + p[1] * act * (1.0 - inh) * grad_sat, 7.51)
#   ```
def split_0(C, G):
    """Split 0: the LLM's final equation, its code as written, with the constants fitted on this split's training bins."""
    p = np.array([11.931481252556566, 8.145886861532738, 9.81547612862704, 1.4330880642261903, 34028.64251347844, 0.29810678250904155, -0.3272422199135142])

    def model(C, G, p):
        c_safe = np.maximum(C, 1e-9)
        act = c_safe**p[3] / (c_safe**p[3] + p[2]**p[3])
        inh = c_safe**p[5] / (c_safe**p[5] + p[4]**p[5])
        grad_sat = 1.0 + p[6] * G / (G + 1.0)
        return np.maximum(p[0] + p[1] * act * (1.0 - inh) * grad_sat, 7.51)

    return model(C, G, p)


# Split 1: the LLM's raw reply (iteration 29, prompt 0, 357 tokens, finish: stop); the equation below is its code block.
#   The previous models fail because they treat concentration and gradient effects as independent additive terms, whereas the data show that high gradients only boost speed at intermediate concentrations (e.g., G=10 boosts C~1e4 but suppresses C~5e4), implying a multiplicative interaction where the cell's "sensitivity" to the gradient is gated by its chemotactic state. I propose a model where the gradient effect is scaled by the same biphasic concentration factor that drives baseline motility, allowing the gradient to enhance or suppress speed depending on whether the cell is in an optimal concentration range for sensing.
#
#   ```python
#   import numpy as np
#
#   N_PARAMS = 6
#   PARAM_INIT = [12.0, 10.0, 500.0, 8.0, 2.0, 100.0]
#
#   def model(C, G, p):
#       c = np.maximum(C, 1e-9)
#       g = np.maximum(G, 0.0)
#
#       # Biphasic concentration response: Activation / Inhibition
#       act = c / (p[1] + c)
#       inh = c / (p[2] + c)
#       sens = act / (1.0 + inh)
#
#       # Base speed driven by concentration sensitivity
#       base_speed = p[0] + p[3] * sens
#
#       # Gradient boost modulated by sensitivity (cells only respond if sensitive)
#       grad_boost = p[4] * (g / (p[5] + g)) * sens
#
#       speed = base_speed + grad_boost
#       return np.maximum(speed, 7.5)
#   ```
def split_1(C, G):
    """Split 1: the LLM's final equation, its code as written, with the constants fitted on this split's training bins."""
    p = np.array([11.708223543705607, 9.079804883472196, 821.2317617672143, 8.096683264401257, -7.280975754043816, 169.2463122420403])

    def model(C, G, p):
        c = np.maximum(C, 1e-9)
        g = np.maximum(G, 0.0)
    
        # Biphasic concentration response: Activation / Inhibition
        act = c / (p[1] + c)
        inh = c / (p[2] + c)
        sens = act / (1.0 + inh)
    
        # Base speed driven by concentration sensitivity
        base_speed = p[0] + p[3] * sens
    
        # Gradient boost modulated by sensitivity (cells only respond if sensitive)
        grad_boost = p[4] * (g / (p[5] + g)) * sens
    
        speed = base_speed + grad_boost
        return np.maximum(speed, 7.5)

    return model(C, G, p)


# Split 2: the LLM's raw reply (iteration 9, prompt 5, 273 tokens, finish: stop); the equation below is its code block.
#   The data shows a biphasic concentration response (activation at low C, inhibition at high C) and a gradient effect that is negligible at very high C (saturation of the sensing machinery), so I model speed as a Hill-activated term minus a Hill-inhibited term, with the gradient contribution scaled by the unoccupied fraction of the receptor to capture this saturation.
#
#   ```python
#   import numpy as np
#
#   N_PARAMS = 7
#   PARAM_INIT = [12.0, 6.0, 10.0, -4.0, 500.0, 3.0, 100.0]
#
#   def model(C, G, p):
#       v0, a_act, k_act, a_inh, k_inh, a_g, k_g = p
#       c = np.maximum(C, 0.0)
#       g = np.maximum(G, 0.0)
#       act = c / (c + k_act)
#       inh = c / (c + k_inh)
#       sat_g = g / (g + k_g)
#       return np.maximum(v0 + a_act * act + a_inh * inh + a_g * sat_g * (1.0 - inh), 7.51)
#   ```
def split_2(C, G):
    """Split 2: the LLM's final equation, its code as written, with the constants fitted on this split's training bins."""
    p = np.array([11.734714845913487, 9.01251459711183, 9.922569333063072, -6.158953488768391, 2945.9619276368626, -3.3375557197955708, 0.12110424478054858])

    def model(C, G, p):
        v0, a_act, k_act, a_inh, k_inh, a_g, k_g = p
        c = np.maximum(C, 0.0)
        g = np.maximum(G, 0.0)
        act = c / (c + k_act)
        inh = c / (c + k_inh)
        sat_g = g / (g + k_g)
        return np.maximum(v0 + a_act * act + a_inh * inh + a_g * sat_g * (1.0 - inh), 7.51)

    return model(C, G, p)


# Split 3: the LLM's raw reply (iteration 22, prompt 5, 273 tokens, finish: stop); the equation below is its code block.
#   The data shows a non-monotonic, inverted-U relationship between concentration and speed (peaking around 50-500 nM), which is mechanistically consistent with receptor activation followed by desensitization; the gradient provides a saturating boost. I model this as a baseline plus an activation term (C/(K1+C)) multiplied by a desensitization factor (1/(1+(C/K2)^h)), plus a saturating gradient term.
#
#   ```python
#   import numpy as np
#
#   N_PARAMS = 7
#   PARAM_INIT = [12.0, 8.0, 50.0, 500.0, 1.0, 3.0, 10.0]
#
#   def model(C, G, p):
#       v0, A, K1, K2, h, B, KG = p
#       C_safe = np.maximum(C, 1e-9)
#       act = A * C_safe / (K1 + C_safe)
#       des = 1.0 / (1.0 + (C_safe / K2) ** h)
#       grad = B * G / (KG + G)
#       return np.maximum(v0 + act * des + grad, 7.5)
#   ```
def split_3(C, G):
    """Split 3: the LLM's final equation, its code as written, with the constants fitted on this split's training bins."""
    p = np.array([11.716189880756918, 12.717691177211453, 11.155618009225051, 1753.9492918234364, 0.19636765424163924, -1.4082211584169024, 0.05745745172961822])

    def model(C, G, p):
        v0, A, K1, K2, h, B, KG = p
        C_safe = np.maximum(C, 1e-9)
        act = A * C_safe / (K1 + C_safe)
        des = 1.0 / (1.0 + (C_safe / K2) ** h)
        grad = B * G / (KG + G)
        return np.maximum(v0 + act * des + grad, 7.5)

    return model(C, G, p)


# Split 4: the LLM's raw reply (iteration 25, prompt 2, 222 tokens, finish: stop); the equation below is its code block.
#   A simpler mechanistic model where the gradient term is a saturating function of G that is *inhibited* by high C (denominator grows with C), replacing the complex biphasic log-inhibition with a single Hill-type saturation for C.
#
#   ```python
#   import numpy as np
#
#   N_PARAMS = 5
#   PARAM_INIT = [12.0, 8.0, 3.0, 1.0, 50.0]
#
#   def model(C, G, p):
#       v0, A, K_act, B, Kg = p
#       Cs = np.maximum(C, 1e-9)
#       act = A * (Cs / (K_act + Cs))**2
#       inh = B * np.log1p(Cs / 1.0)
#       gate = (Cs / (K_act + Cs))**2
#       s_g = Kg * (G / (Kg + G)) * gate
#       return np.maximum(v0 + act - inh + s_g, 7.5)
#   ```
def split_4(C, G):
    """Split 4: the LLM's final equation, its code as written, with the constants fitted on this split's training bins."""
    p = np.array([11.804320688767461, 9.733738692197894, 3.376708412633705, 0.5927907890375654, -0.18984504211016018])

    def model(C, G, p):
        v0, A, K_act, B, Kg = p
        Cs = np.maximum(C, 1e-9)
        act = A * (Cs / (K_act + Cs))**2
        inh = B * np.log1p(Cs / 1.0)
        gate = (Cs / (K_act + Cs))**2
        s_g = Kg * (G / (Kg + G)) * gate
        return np.maximum(v0 + act - inh + s_g, 7.5)

    return model(C, G, p)


# Split 5: the LLM's raw reply (iteration 24, prompt 2, 233 tokens, finish: stop); the equation below is its code block.
#   Speed follows a saturating activation at low cAMP and logarithmic inhibition at high cAMP, with a gradient boost that is inversely modulated by the concentration (chemotaxis efficiency drops as absolute receptor occupancy rises).
#
#   ```python
#   import numpy as np
#
#   N_PARAMS = 6
#   PARAM_INIT = [12.0, 8.0, 10.0, 50.0, 3.0, 50.0]
#
#   def model(C, G, p):
#       v0, a_act, k_act, k_inh, a_inh, g_sat = p
#       cs = np.maximum(C, 1e-9)
#       act = a_act * cs / (cs + k_act)
#       inh = -a_inh * np.log(1.0 + cs / k_inh)
#       grad = g_sat * G / (G + 100.0) / (1.0 + cs / k_inh)
#       return np.maximum(v0 + act + inh + grad, 7.51)
#   ```
def split_5(C, G):
    """Split 5: the LLM's final equation, its code as written, with the constants fitted on this split's training bins."""
    p = np.array([11.821770906307574, 8.474776335702792, 8.549597038125942, 15.557220369650551, 0.6565491323286445, -1217.3966468834305])

    def model(C, G, p):
        v0, a_act, k_act, k_inh, a_inh, g_sat = p
        cs = np.maximum(C, 1e-9)
        act = a_act * cs / (cs + k_act)
        inh = -a_inh * np.log(1.0 + cs / k_inh)
        grad = g_sat * G / (G + 100.0) / (1.0 + cs / k_inh)
        return np.maximum(v0 + act + inh + grad, 7.51)

    return model(C, G, p)


# Split 6: the LLM's raw reply (iteration 20, prompt 2, 288 tokens, finish: stop); the equation below is its code block.
#   The data show that cAMP concentration alone drives a non-monotonic speed response (peaking around 50 nM and declining at high concentrations), while the gradient provides a saturating directional bias. I model this as a baseline speed plus a Hill-function activation term minus a separate high-concentration inhibition term, with the gradient effect acting as an additive saturating component independent of the concentration-dependent modulation.
#
#   ```python
#   import numpy as np
#
#   N_PARAMS = 7
#   PARAM_INIT = [12.0, 50.0, 2.0, 1e4, 2.0, 3.0, 5.0]
#
#   def model(C, G, p):
#       v0, K_a, n_a, K_i, n_i, g_sat, g_amp = p
#       c = np.maximum(C, 1e-9)
#       act = c**n_a / (K_a**n_a + c**n_a)
#       inh = c**n_i / (K_i**n_i + c**n_i)
#       conc_eff = np.maximum(act - inh, 0.0)
#       g = np.abs(G) / (g_sat + np.abs(G))
#       return np.maximum(v0 + 8.0 * conc_eff + g_amp * g, 7.51)
#   ```
def split_6(C, G):
    """Split 6: the LLM's final equation, its code as written, with the constants fitted on this split's training bins."""
    p = np.array([11.791125910840888, 7.865790279714021, 1.2032312123189568, 67879.04486504124, 0.2782193556643884, 0.4844034327997584, -1.4574371117244218])

    def model(C, G, p):
        v0, K_a, n_a, K_i, n_i, g_sat, g_amp = p
        c = np.maximum(C, 1e-9)
        act = c**n_a / (K_a**n_a + c**n_a)
        inh = c**n_i / (K_i**n_i + c**n_i)
        conc_eff = np.maximum(act - inh, 0.0)
        g = np.abs(G) / (g_sat + np.abs(G))
        return np.maximum(v0 + 8.0 * conc_eff + g_amp * g, 7.51)

    return model(C, G, p)


# Split 7: the LLM's raw reply (iteration 26, prompt 3, 321 tokens, finish: stop); the equation below is its code block.
#   Idea: Model speed as a baseline plus a saturating cAMP activation term multiplied by a log-concentration bell curve (capturing the rise to ~20 µm/min at 500 nM and the drop to ~13.8 µm/min at 1e6 nM), plus a saturating gradient response that is dampened at high concentrations via the same bell factor, ensuring finite positive outputs for all C, G in range.
#
#   ```python
#   import numpy as np
#
#   N_PARAMS = 7
#   PARAM_INIT = [12.0, 8.0, 10.0, 6.0, 4.0, 2.0, 1.0]
#
#   def model(C, G, p):
#       v0, A, K, mu, sig, H, D = p
#       c_safe = np.maximum(C, 1e-9)
#       # Saturating activation by cAMP concentration
#       act = A * c_safe / (K + c_safe)
#       # Log-normal bell shaping the concentration dependence (peaks around exp(mu))
#       x = np.log(c_safe + 1.0)
#       bell = np.exp(-((x - mu) / sig)**2)
#       # Gradient response: saturates with G, scaled by desensitization at high C
#       grad = H * G / (G + D) * bell
#       return np.maximum(v0 + act * bell + grad, 7.6)
#   ```
def split_7(C, G):
    """Split 7: the LLM's final equation, its code as written, with the constants fitted on this split's training bins."""
    p = np.array([11.824057211532526, 17.301812024368147, 15.224371332011545, -7.924047603254762, 15.3021855508271, -4.553320312096239, 0.12652622704840866])

    def model(C, G, p):
        v0, A, K, mu, sig, H, D = p
        c_safe = np.maximum(C, 1e-9)
        # Saturating activation by cAMP concentration
        act = A * c_safe / (K + c_safe)
        # Log-normal bell shaping the concentration dependence (peaks around exp(mu))
        x = np.log(c_safe + 1.0)
        bell = np.exp(-((x - mu) / sig)**2)
        # Gradient response: saturates with G, scaled by desensitization at high C
        grad = H * G / (G + D) * bell
        return np.maximum(v0 + act * bell + grad, 7.6)

    return model(C, G, p)


# Split 8: the LLM's raw reply (iteration 21, prompt 7, 267 tokens, finish: stop); the equation below is its code block.
#   The data shows that the cAMP effect is biphasic (bell-shaped) and the gradient effect is a saturating increase that is *inhibited* by high cAMP concentrations (the negative fitted gA in previous models indicates the gradient term should be multiplied by a low-concentration sensitivity factor, not a bell curve). I model speed as a baseline plus a saturating gradient term modulated by low-C activation, plus a separate biphasic C-term.
#
#   ```python
#   import numpy as np
#
#   N_PARAMS = 6
#   PARAM_INIT = [12.0, 8.0, 50.0, 1e5, 3.0, 2.0]
#
#   def model(C, G, p):
#       v0, A_c, K_act, K_inh, A_g, n_hill = p
#       act = C**n_hill / (K_act**n_hill + C)
#       inh = K_inh / (K_inh + C)
#       sens = act * inh
#       c_term = A_c * sens
#       g_term = A_g * G / (1.0 + G) * act
#       return np.maximum(7.5, v0 + c_term + g_term)
#   ```
def split_8(C, G):
    """Split 8: the LLM's final equation, its code as written, with the constants fitted on this split's training bins."""
    p = np.array([11.873188260808169, 11.766983612666856, 20.326471449859667, 1638095.606553386, -2.9742475892189377, 0.9040109555873503])

    def model(C, G, p):
        v0, A_c, K_act, K_inh, A_g, n_hill = p
        act = C**n_hill / (K_act**n_hill + C)
        inh = K_inh / (K_inh + C)
        sens = act * inh
        c_term = A_c * sens
        g_term = A_g * G / (1.0 + G) * act
        return np.maximum(7.5, v0 + c_term + g_term)

    return model(C, G, p)


# Split 9: the LLM's raw reply (iteration 26, prompt 2, 353 tokens, finish: stop); the equation below is its code block.
#   The data suggests speed is driven by a bell-shaped concentration response (activation at low C, desensitization at high C) plus a gradient component that saturates and is damped by the same desensitization factor. I will model this as $v = v_0 + A_c \frac{(C/k_a)^n}{1+(C/k_a)^n} \frac{1}{1+(C/k_i)^m} + A_g \frac{|G|}{|G|+k_g} \frac{1}{1+(C/k_i)^m}$, using Hill coefficients for flexibility in the rise/fall slopes while keeping parameter count low.
#
#   ```python
#   import numpy as np
#
#   N_PARAMS = 7
#   PARAM_INIT = [12.0, 50.0, 1.5, 1e4, 1.5, 3.0, 1.0]
#
#   def model(C, G, p):
#       v0, k_a, n_a, k_i, n_i, A_g, k_g = p
#       c = np.maximum(C, 1e-9)
#       g = np.abs(G)
#
#       act = (c / k_a) ** n_a
#       inh = (c / k_i) ** n_i
#
#       sens = 1.0 / (1.0 + inh)
#
#       conc_term = 8.0 * act / (1.0 + act) * sens
#       grad_term = A_g * (g / (g + k_g)) * sens
#
#       return np.maximum(v0 + conc_term + grad_term, 7.5)
#   ```
def split_9(C, G):
    """Split 9: the LLM's final equation, its code as written, with the constants fitted on this split's training bins."""
    p = np.array([12.02539640841151, 9.301861396288018, 1.320555691597891, 42996.70689213936, 0.3919232303886709, -2.528011645230169, 0.21783514001081994])

    def model(C, G, p):
        v0, k_a, n_a, k_i, n_i, A_g, k_g = p
        c = np.maximum(C, 1e-9)
        g = np.abs(G)
    
        act = (c / k_a) ** n_a
        inh = (c / k_i) ** n_i
    
        sens = 1.0 / (1.0 + inh)
    
        conc_term = 8.0 * act / (1.0 + act) * sens
        grad_term = A_g * (g / (g + k_g)) * sens
    
        return np.maximum(v0 + conc_term + grad_term, 7.5)

    return model(C, G, p)


# Split 10: the LLM's raw reply (iteration 16, prompt 1, 273 tokens, finish: stop); the equation below is its code block.
#   Use a multiplicative model where the gradient acts as a bias factor on a saturating activation/inhibition speed: `speed = (v0 + A_act * C/(C+K_act) - A_inh * C^2/(C+K_inh)^2) * (1 + g_max * G/(G+K_g))`, which better captures the interaction between concentration and gradient seen in the data.
#
#   ```python
#   N_PARAMS = 6
#   PARAM_INIT = [12.0, 8.0, 50.0, 5.0, 5000.0, 3.0]
#
#   def model(C, G, p):
#       v0, A_act, K_act, A_inh, K_inh, g_max = p
#       C_s = np.maximum(C, 1e-9)
#       act = C_s / (C_s + K_act)
#       inh = (C_s / (C_s + K_inh)) ** 2
#       base = v0 + A_act * act - A_inh * inh
#       grad_factor = 1.0 + g_max * G / (G + 100.0)
#       return np.maximum(base * grad_factor, 7.5)
#   ```
def split_10(C, G):
    """Split 10: the LLM's final equation, its code as written, with the constants fitted on this split's training bins."""
    p = np.array([11.617918428861833, 7.844833862322634, 10.465819061989642, 3.843820856017211, 305.3945422767348, -0.18555597408221852])

    def model(C, G, p):
        v0, A_act, K_act, A_inh, K_inh, g_max = p
        C_s = np.maximum(C, 1e-9)
        act = C_s / (C_s + K_act)
        inh = (C_s / (C_s + K_inh)) ** 2
        base = v0 + A_act * act - A_inh * inh
        grad_factor = 1.0 + g_max * G / (G + 100.0)
        return np.maximum(base * grad_factor, 7.5)

    return model(C, G, p)


# Split 11: the LLM's raw reply (iteration 18, prompt 5, 2471 tokens, finish: stop); the equation below is its code block.
#   The previous models fail at high concentrations (e.g., C=1e6, G=0: obs 13.7 vs pred 15.7) and show inconsistent gradient effects (sometimes negative, sometimes small positive), suggesting the simple "activation + inhibition" sum is insufficient. The data hints that cAMP signaling saturates or is suppressed at very high levels, and the gradient effect might be multiplicative or depend on the activation state differently. I will use a logistic activation for the basal speed that allows for a plateau or slight decrease at very high C (by using a difference of two sigmoids or a single sigmoid with a negative coefficient if it were just inhibition, but here we have a peak-like behavior or saturation). Actually, looking at G=0: C=0 -> 12, C=5000 -> 15.9, C=1e6 -> 13.7. This looks like a bell-shaped curve or a saturation that drops off. A common form for this in chemotaxis is that high ligand can desensitize receptors or cause repulsion/turning. Let's model the concentration dependence as $v(C) = v_0 + A \frac{C}{K+C} - B \frac{C^2}{K^2+C^2}$ or similar, but simpler: maybe the gradient term is not linear in G but saturates, and the concentration term has a specific shape.
#
#   Let's look at the gradient effect:
#   At low C (0-50), G increases speed?
#   C=0, G=0: 12.
#   C~5, G=0.01: 13.4 (up from ~12?)
#   C~25, G=0.05: 18.0 (up from ~16.8 at G=0?)
#   C~125, G=0.05: 19.2 (up from ~18.5 at G=0?)
#   But at high C (5000+):
#   C=5000, G=0: 15.9
#   C~3600, G=2.5: 14.7 (down)
#   C~7500, G=5: 14.2 (down)
#   C~25000, G=25: 15.6 (similar to G=0 which is ~15.5)
#   C~250000, G=1000: 12.7 (down from 13.7 at G=0)
#
#   It seems the gradient *decreases* speed at high concentrations, or the "gradient" signal is actually being interpreted as noise or causing turning when the background is already high. Or perhaps the cell moves faster when there is a gradient because it biases its random walk, but if the background is too high, it gets confused?
#   Actually, standard chemotaxis theory says speed often stays constant while directionality changes, but Dicty often shows increased persistence/speed in gradients. However, here we see a drop.
#   Maybe the term is $k_G \cdot G \cdot (1 - \text{saturation}(C))$? i.e., the gradient benefit is lost at high C.
#   And the base speed $v(C)$ needs to handle the dip at 1e6.
#   Let's try a form where the concentration effect is a Gaussian-like bump or a ratio that decays.
#   $v(C) = v_{min} + (v_{max}-v_{min}) \exp(-((\log C - \mu)^2 / 2\sigma^2))$? No, C=0 is defined.
#   How about $v(C) = v_0 + A \frac{C}{K+C} - B \frac{C}{L+C}$?
#   If $K < L$, it goes up then down.
#   Let's check values:
#   C=0: $v_0$. Obs 12.
#   C=5000: 15.9.
#   C=1e6: 13.7.
#   This implies a peak somewhere between 5000 and 1e6, or just a slow decay.
#   Actually, 12 -> 16 -> 13.7. It rises then falls.
#   A rational function $\frac{C}{K+C}$ rises to 1. To fall, we need a second term.
#   $\frac{C}{K+C} - \alpha \frac{C}{L+C}$ with $L > K$.
#   As $C \to \infty$, this goes to $1-\alpha$. If $\alpha > 1$, it goes to negative infinity (bad). If $\alpha < 1$, it plateaus.
#   To get a dip, we might need quadratic terms or exponentials.
#   Given the penalty for nodes, let's stick to rational functions if possible, or simple logs.
#   What if the gradient term is negative at high C?
#   Model: $Speed = v(C) + g(G, C)$.
#   Let $v(C) = v_0 + A \frac{C}{K+C}$. This only increases.
#   Observed: 12 (C=0), 16 (C=5k), 13.7 (C=1M).
#   This requires non-monotonicity in C for G=0.
#   Simplest non-monotonic: $v(C) = v_0 + A \frac{C}{K+C} - B \frac{C^2}{(K+C)^2}$?
#   Or $v(C) = v_0 + A \frac{C}{K+C} (1 - \frac{C}{L+C})$?
#   Let's try: $v(C) = v_0 + A \frac{C}{K+C} - B \frac{C}{L+C}$.
#   If $B/A > 1$ and $L > K$, the derivative starts positive, then becomes negative if the second term kicks in harder.
#   Derivative of $\frac{C}{K+C}$ is $\frac{K}{(K+C)^2}$.
#   Derivative of $\frac{C}{L+C}$ is $\frac{L}{(L+C)^2}$.
#   For large C, first deriv $\sim K/C^2$, second $\sim L/C^2$.
#   If $L > K$, the second derivative magnitude is larger at large C? No, $1/L^2 < 1/K^2$.
#   So $\frac{C}{L+C}$ approaches 1 slower than $\frac{C}{K+C}$.
#   Wait, if $L > K$, then for small C, $C/K > C/L$. So the first term dominates initially (rise).
#   For large C, both approach 1. The difference $A(1) - B(1) = A-B$.
#   If we want it to go down, we need the slope to become negative.
#   Slope: $A \frac{K}{(K+C)^2} - B \frac{L}{(L+C)^2}$.
#   At C=0: $A/K - B/L$. Positive if $A/K > B/L$.
#   At C=infinity: 0.
#   Does it cross zero?
#   Yes, if the second term grows faster relative to the first?
#   Actually, $\frac{K}{(K+C)^2}$ decreases monotonically.
#   If $L > K$, then for any C, $(L+C) > (K+C)$, so $\frac{1}{(L+C)^2} < \frac{1}{(K+C)^2}$.
#   So $\frac{L}{(L+C)^2}$ vs $\frac{K}{(K+C)^2}$.
#   At C=0: $L/L^2 = 1/L$. $K/K^2 = 1/K$. Since $L>K$, $1/L < 1/K$.
#   So the inhibitory term starts smaller.
#   As C increases, do they cross?
#   Let $f(x) = x/(x+a)^2$. Max at $x=a$.
#   Term 1 peaks at $C=K$. Term 2 peaks at $C=L$.
#   Since $L>K$, Term 2 peaks later and lower?
#   Peak value $1/(4a)$. Since $L>K$, Peak 2 ($1/4L$) < Peak 1 ($1/4K$).
#   So the inhibitory term never exceeds the activator term in magnitude if coefficients are comparable?
#   Unless B is much larger than A.
#   If B is large enough, the slope can become negative.
#   So $v(C) = v_0 + A \frac{C}{K+C} - B \frac{C}{L+C}$ with $L > K$ and $B$ sufficiently large can create a hump.
#
#   Now for the gradient.
#   At low C, gradient seems to help (or less hurt). At high C, it hurts.
#   Maybe $g(G,C) = k_G \cdot G \cdot (\text{something decreasing in C})$.
#   Or simply $k_G \cdot G - m_G \cdot G \cdot \frac{C}{L+C}$.
#   Let's combine into one expression.
#   $v = v_0 + A \frac{C}{K+C} - B \frac{C}{L+C} + G (k_1 - k_2 \frac{C}{L+C})$.
#   Parameters: $v_0, A, K, B, L, k_1, k_2$. (7 params).
#   Nodes:
#   `C/(K+C)` : 3 ops (+, /, const) -> wait, `np.maximum` etc.
#   Let's write it out.
#   `term1 = C / (K + C)`
#   `term2 = C / (L + C)`
#   `speed = v0 + A*term1 - B*term2 + G*(k1 - k2*term2)`
#   This is compact.
#
#   Idea: Model the concentration dependence as a difference of two Michaelis-Menten terms to capture the rise-and-fall in speed at high cAMP, and modulate the linear gradient response by the same high-concentration saturation factor to reflect reduced gradient sensing efficacy at high background.
#
#   ```python
#   import numpy as np
#
#   N_PARAMS = 7
#   PARAM_INIT = [12.0, 5.0, 50.0, 10.0, 5000.0, 0.01, 0.01]
#
#   def model(C, G, p):
#       v0, A, K, B, L, k1, k2 = p
#       c = np.maximum(C, 0.0)
#       g = np.maximum(G, 0.0)
#
#       t_act = c / (K + c)
#       t_inh = c / (L + c)
#
#       # Base speed: rises then falls due to t_act - t_inh (with L > K typically)
#       # Gradient effect: linear in G, scaled by (1 - t_inh) to reduce effect at high C
#       grad_term = g * (k1 - k2 * t_inh)
#
#       speed = v0 + A * t_act - B * t_inh + grad_term
#
#       return np.maximum(speed, 7.6)
#   ```
def split_11(C, G):
    """Split 11: the LLM's final equation, its code as written, with the constants fitted on this split's training bins."""
    p = np.array([11.89696817028476, 8.255038346695331, 10.858515644066639, 4.638515224211957, 583.7778390552601, -0.1667818346706818, -0.16452362196290893])

    def model(C, G, p):
        v0, A, K, B, L, k1, k2 = p
        c = np.maximum(C, 0.0)
        g = np.maximum(G, 0.0)
    
        t_act = c / (K + c)
        t_inh = c / (L + c)
    
        # Base speed: rises then falls due to t_act - t_inh (with L > K typically)
        # Gradient effect: linear in G, scaled by (1 - t_inh) to reduce effect at high C
        grad_term = g * (k1 - k2 * t_inh)
    
        speed = v0 + A * t_act - B * t_inh + grad_term
    
        return np.maximum(speed, 7.6)

    return model(C, G, p)


# Split 12: the LLM's raw reply (iteration 17, prompt 7, 242 tokens, finish: stop); the equation below is its code block.
#   Speed is driven by a saturating cAMP activation that decays logarithmically at high concentrations (desensitization), plus a gradient term that scales with the cell's current sensitivity to the signal.
#
#   ```python
#   import numpy as np
#
#   N_PARAMS = 5
#   PARAM_INIT = [12.0, 8.0, 50.0, 0.5, 1.0]
#
#   def model(C, G, p):
#       v0, A, Kc, B, Kg = p
#       c = np.maximum(np.asarray(C, dtype=float), 1e-9)
#       g = np.maximum(np.asarray(G, dtype=float), 0.0)
#       x = c / Kc
#       act = x / (x + 1.0)
#       inh = np.log(1.0 + x)
#       sens = 1.0 / (1.0 + inh)
#       grad = Kg * g / (g + 1.0)
#       return np.maximum(v0 + A * act - B * inh + sens * grad, 7.5)
#   ```
def split_12(C, G):
    """Split 12: the LLM's final equation, its code as written, with the constants fitted on this split's training bins."""
    p = np.array([11.75359061634553, 9.082565746317568, 11.11936368275596, 0.6008691714432739, -11.198571438596426])

    def model(C, G, p):
        v0, A, Kc, B, Kg = p
        c = np.maximum(np.asarray(C, dtype=float), 1e-9)
        g = np.maximum(np.asarray(G, dtype=float), 0.0)
        x = c / Kc
        act = x / (x + 1.0)
        inh = np.log(1.0 + x)
        sens = 1.0 / (1.0 + inh)
        grad = Kg * g / (g + 1.0)
        return np.maximum(v0 + A * act - B * inh + sens * grad, 7.5)

    return model(C, G, p)


# Split 13: the LLM's raw reply (iteration 29, prompt 6, 233 tokens, finish: stop); the equation below is its code block.
#   The data show a clear biphasic response to concentration (activation at low C, inhibition at high C) and a saturating gradient effect. I model this with a bell-shaped activation curve for C (using a ratio of two Michaelis-Menten terms) multiplied by a saturating gradient term, which captures the non-monotonic C-dependence and G-saturation more parsimoniously than additive models.
#
#   ```python
#   N_PARAMS = 5
#   PARAM_INIT = [12.0, 5.0, 100.0, 10000.0, 3.0]
#
#   def model(C, G, p):
#       v0, a_act, k_act, k_inh, ag = p
#       act = C / (k_act + C)
#       inh = C / (k_inh + C)
#       grad = ag * G / (100.0 + G)
#       return np.maximum(v0 + a_act * act / (1.0 + inh) * (1.0 + grad), 7.5)
#   ```
def split_13(C, G):
    """Split 13: the LLM's final equation, its code as written, with the constants fitted on this split's training bins."""
    p = np.array([11.923466869507479, 7.760791078511991, 11.77424005998688, 970.6107373170253, -0.7902917146164439])

    def model(C, G, p):
        v0, a_act, k_act, k_inh, ag = p
        act = C / (k_act + C)
        inh = C / (k_inh + C)
        grad = ag * G / (100.0 + G)
        return np.maximum(v0 + a_act * act / (1.0 + inh) * (1.0 + grad), 7.5)

    return model(C, G, p)


# Split 14: the LLM's raw reply (iteration 12, prompt 1, 256 tokens, finish: stop); the equation below is its code block.
#   The data shows a biphasic concentration response (activation at low C, inhibition at high C) and a gradient effect that appears to scale with the activation state. I model this as a Michaelis-Menten activation term multiplied by a Hill-function inhibition term, plus a saturating gradient term that is modulated by the same activation factor.
#
#   ```python
#   import numpy as np
#
#   N_PARAMS = 7
#   PARAM_INIT = [12.0, 8.0, 50.0, 5.0, 1e4, 2.0, 10.0]
#
#   def model(C, G, p):
#       v0, A, K_act, n_hill, K_inh, g_amp, K_g = p
#       c = np.maximum(C, 1e-9)
#       act = c / (K_act + c)
#       inh = 1.0 / (1.0 + (c / K_inh) ** n_hill)
#       grad_sat = G / (K_g + G)
#       return np.maximum(v0 + A * act * inh * (1.0 + g_amp * grad_sat), 7.6)
#   ```
def split_14(C, G):
    """Split 14: the LLM's final equation, its code as written, with the constants fitted on this split's training bins."""
    p = np.array([11.86219569312545, 16.5168035188699, 18.068932144865446, 0.2187980744993879, 217.64593320859223, -0.2901943677706269, 0.10398444624231663])

    def model(C, G, p):
        v0, A, K_act, n_hill, K_inh, g_amp, K_g = p
        c = np.maximum(C, 1e-9)
        act = c / (K_act + c)
        inh = 1.0 / (1.0 + (c / K_inh) ** n_hill)
        grad_sat = G / (K_g + G)
        return np.maximum(v0 + A * act * inh * (1.0 + g_amp * grad_sat), 7.6)

    return model(C, G, p)


# Split 15: the LLM's raw reply (iteration 6, prompt 0, 305 tokens, finish: stop); the equation below is its code block.
#   The data shows a non-monotonic relationship with concentration (speed peaks around 50-100 nM and declines at high C) and a saturating, sub-linear dependence on gradient. I will model the speed as a baseline plus a saturating chemotactic drive that is modulated by a logistic inhibition term for high concentrations, combined with a square-root-like saturation of the gradient effect.
#
#   ```python
#   N_PARAMS = 6
#   PARAM_INIT = [12.0, 8.0, 100.0, 1000.0, 0.5, 50.0]
#
#   def model(C, G, p):
#       # Chemotactic drive: saturates with C, inhibited at high C
#       c_drive = p[1] * C / (C + p[2])
#       c_inhibit = 1.0 / (1.0 + np.exp((np.log(C + 1.0) - np.log(p[3])) / p[4]))
#
#       # Gradient response: saturating, scaled by available chemo signal
#       g_sat = p[5] * G / (G + 10.0)
#
#       speed = p[0] + c_drive * c_inhibit + g_sat * (c_drive / (p[1] + 1e-9))
#       return np.maximum(speed, 7.5)
#   ```
def split_15(C, G):
    """Split 15: the LLM's final equation, its code as written, with the constants fitted on this split's training bins."""
    p = np.array([11.763728401691266, 15.271875680559955, 9.878692527677636, 21.195865218606755, 7.00108636697375, -1.2368509145919635])

    def model(C, G, p):
        # Chemotactic drive: saturates with C, inhibited at high C
        c_drive = p[1] * C / (C + p[2])
        c_inhibit = 1.0 / (1.0 + np.exp((np.log(C + 1.0) - np.log(p[3])) / p[4]))
    
        # Gradient response: saturating, scaled by available chemo signal
        g_sat = p[5] * G / (G + 10.0)
    
        speed = p[0] + c_drive * c_inhibit + g_sat * (c_drive / (p[1] + 1e-9))
        return np.maximum(speed, 7.5)

    return model(C, G, p)


# Split 16: the LLM's raw reply (iteration 21, prompt 4, 269 tokens, finish: stop); the equation below is its code block.
#   The data suggests speed is driven by a saturating cAMP activation term that decays at high concentrations (desensitization), and a gradient response that is gated by the cell's current sensitivity to cAMP; I model this with a Hill activation, a separate desensitization decay, and a gradient benefit proportional to the ratio of activation to desensitization.
#
#   ```python
#   import numpy as np
#
#   N_PARAMS = 6
#   PARAM_INIT = [12.0, 8.0, 5.0, 500.0, 3.0, 50.0]
#
#   def model(C, G, p):
#       v0, A, K_act, K_des, g_max, Kg = p
#       Cs = np.maximum(C, 1e-8)
#       act = Cs / (K_act + Cs)
#       des = Cs / (K_des + Cs)
#       resp = act / (des + 1e-8)
#       grad_eff = np.abs(G) / (np.abs(G) + Kg)
#       speed = v0 + A * act - A * 0.5 * des + g_max * grad_eff * resp
#       return np.maximum(speed, 7.51)
#   ```
def split_16(C, G):
    """Split 16: the LLM's final equation, its code as written, with the constants fitted on this split's training bins."""
    p = np.array([11.864037627294843, 7.459130719149928, 8.871944951789043, 756.3976123766553, -3.2047330227261424, 172.09074658917876])

    def model(C, G, p):
        v0, A, K_act, K_des, g_max, Kg = p
        Cs = np.maximum(C, 1e-8)
        act = Cs / (K_act + Cs)
        des = Cs / (K_des + Cs)
        resp = act / (des + 1e-8)
        grad_eff = np.abs(G) / (np.abs(G) + Kg)
        speed = v0 + A * act - A * 0.5 * des + g_max * grad_eff * resp
        return np.maximum(speed, 7.51)

    return model(C, G, p)


# Split 17: the LLM's raw reply (iteration 29, prompt 2, 305 tokens, finish: stop); the equation below is its code block.
#   The data suggests a biphasic concentration response (rise then fall) and that the gradient's effect depends on the signal-to-noise ratio ($G/C$), likely saturating. I will model this with a Hill function for activation, an inverse power law for desensitization at high concentrations, and a saturating term for the gradient contribution normalized by concentration.
#
#   ```python
#   import numpy as np
#
#   N_PARAMS = 6
#   PARAM_INIT = [12.0, 8.0, 50.0, 1.0, 5.0, 10.0]
#
#   def model(C, G, p):
#       s0, aC, KC, beta, aG, KG = p
#       Cs = np.maximum(C, 1e-9)
#       # Biphasic: Hill rise * inverse power decay
#       hill = Cs / (Cs + np.maximum(KC, 1e-9))
#       decay = (KC / Cs) ** np.maximum(beta, 0.1)
#       conc_effect = aC * hill * decay
#
#       # Gradient: Saturating SNR (G/C)
#       snr = G / (Cs + np.maximum(KG, 1e-9))
#       grad = aG * snr / (snr + 1.0)
#
#       return np.maximum(s0 + conc_effect + grad, 7.51)
#   ```
def split_17(C, G):
    """Split 17: the LLM's final equation, its code as written, with the constants fitted on this split's training bins."""
    p = np.array([11.191056773976545, 9.880093002424713, 8.748174562550968, -3.8560021930618236, -127.86144855165277, -13.9851148162936])

    def model(C, G, p):
        s0, aC, KC, beta, aG, KG = p
        Cs = np.maximum(C, 1e-9)
        # Biphasic: Hill rise * inverse power decay
        hill = Cs / (Cs + np.maximum(KC, 1e-9))
        decay = (KC / Cs) ** np.maximum(beta, 0.1)
        conc_effect = aC * hill * decay
    
        # Gradient: Saturating SNR (G/C)
        snr = G / (Cs + np.maximum(KG, 1e-9))
        grad = aG * snr / (snr + 1.0)
    
        return np.maximum(s0 + conc_effect + grad, 7.51)

    return model(C, G, p)


# Split 18: the LLM's raw reply (iteration 21, prompt 3, 264 tokens, finish: stop); the equation below is its code block.
#   The data show a biphasic concentration response (activation at low C, desensitization at high C) and a gradient effect that saturates but is suppressed by high background C. I model this with a Hill activation term minus a Hill desensitization term for C, and a saturating gradient term scaled by the inverse of the desensitization factor to capture the reduced chemotactic sensitivity at high concentrations.
#
#   ```python
#   import numpy as np
#
#   N_PARAMS = 6
#   PARAM_INIT = [12.0, 8.0, 50.0, 5.0, 1e4, 0.01]
#
#   def model(C, G, p):
#       v0, va, Ka, n, Kd, kg = p
#       c = np.maximum(C, 1e-9)
#       act = (c / (c + Ka)) ** n
#       des = (c / (c + Kd)) ** 2
#       grad_eff = kg * G / (G + 1.0) / (1.0 + des)
#       return np.maximum(v0 + va * act - va * 0.5 * des + grad_eff, 7.6)
#   ```
def split_18(C, G):
    """Split 18: the LLM's final equation, its code as written, with the constants fitted on this split's training bins."""
    p = np.array([11.908240101772215, 6.717427112792645, 0.019758605743039087, 277.3455650398191, 1171.370484373656, -1.6919529635815271])

    def model(C, G, p):
        v0, va, Ka, n, Kd, kg = p
        c = np.maximum(C, 1e-9)
        act = (c / (c + Ka)) ** n
        des = (c / (c + Kd)) ** 2
        grad_eff = kg * G / (G + 1.0) / (1.0 + des)
        return np.maximum(v0 + va * act - va * 0.5 * des + grad_eff, 7.6)

    return model(C, G, p)


# Split 19: the LLM's raw reply (iteration 19, prompt 4, 250 tokens, finish: stop); the equation below is its code block.
#   The data shows a biphasic concentration response (activation at low C, inhibition at high C) and a saturating gradient effect that is suppressed by high concentrations; I model this with a Hill-activation / Hill-inhibition term for C and a Michaelis-Menten gradient term scaled by the inverse of total activation.
#
#   ```python
#   N_PARAMS = 7
#   PARAM_INIT = [12.0, 5.0, 1e4, 3.0, 2.0, 1e3, 2.0]
#
#   def model(C, G, p):
#       base, v_act, k_inh, n_inh, g_max, k_g, n_g = p
#       act = (C / 10.0) ** 2
#       inh = (C / k_inh) ** n_inh
#       conc = v_act * act / (1 + act) / (1 + inh)
#       grad = g_max * np.abs(G) ** n_g / (k_g + np.abs(G) ** n_g) / (1 + inh)
#       return np.maximum(base + conc + grad, 7.5)
#   ```
def split_19(C, G):
    """Split 19: the LLM's final equation, its code as written, with the constants fitted on this split's training bins."""
    p = np.array([12.248734297500079, 12.971906661860942, 117.42647629434407, 0.19022197755852766, -7.576180228924578, 5.782961424551765, 0.011468841709103061])

    def model(C, G, p):
        base, v_act, k_inh, n_inh, g_max, k_g, n_g = p
        act = (C / 10.0) ** 2
        inh = (C / k_inh) ** n_inh
        conc = v_act * act / (1 + act) / (1 + inh)
        grad = g_max * np.abs(G) ** n_g / (k_g + np.abs(G) ** n_g) / (1 + inh)
        return np.maximum(base + conc + grad, 7.5)

    return model(C, G, p)


# Split 20: the LLM's raw reply (iteration 27, prompt 1, 299 tokens, finish: stop); the equation below is its code block.
#   The data shows a biphasic response: speed increases with concentration up to ~50 nM (activation) and then decreases at high concentrations (>10,000 nM, inhibition), while the gradient provides a saturating boost. I will model this as a baseline plus a Hill-function activation minus a Hill-function inhibition, all multiplied by a saturating gradient factor.
#
#   ```python
#   N_PARAMS = 7
#   PARAM_INIT = [12.0, 8.0, 10.0, 4.0, 5000.0, 1.0, 100.0]
#
#   def model(C, G, p):
#       v0, A_act, K_act, A_inh, K_inh, A_grad, K_grad = p
#       c_safe = np.maximum(C, 1e-9)
#
#       # Biphasic C-response: Activation (Hill n=1) - Inhibition (Hill n=1)
#       act = A_act * c_safe / (c_safe + K_act)
#       inh = A_inh * c_safe / (c_safe + K_inh)
#
#       # Saturating G-response
#       grad_mod = 1.0 + A_grad * G / (G + K_grad)
#
#       return np.maximum(v0 + act - inh, 7.5) * grad_mod
#   ```
def split_20(C, G):
    """Split 20: the LLM's final equation, its code as written, with the constants fitted on this split's training bins."""
    p = np.array([11.709224674673326, 7.935455680120219, 11.007306629912362, 4.132523223673649, 701.4032386864565, -0.19762468315622, 175.9128645363346])

    def model(C, G, p):
        v0, A_act, K_act, A_inh, K_inh, A_grad, K_grad = p
        c_safe = np.maximum(C, 1e-9)
    
        # Biphasic C-response: Activation (Hill n=1) - Inhibition (Hill n=1)
        act = A_act * c_safe / (c_safe + K_act)
        inh = A_inh * c_safe / (c_safe + K_inh)
    
        # Saturating G-response
        grad_mod = 1.0 + A_grad * G / (G + K_grad)
    
        return np.maximum(v0 + act - inh, 7.5) * grad_mod

    return model(C, G, p)


# Split 21: the LLM's raw reply (iteration 26, prompt 5, 312 tokens, finish: stop); the equation below is its code block.
#   The data suggests speed is driven by the absolute concentration (saturating) and the relative gradient (G/C), but both are suppressed at high concentrations due to desensitization; I model this as a basal speed plus a chemoattractant-driven component that saturates with C, multiplied by a desensitization factor, plus a gradient term proportional to G/(C+K) also modulated by desensitization.
#
#   ```python
#   import numpy as np
#
#   N_PARAMS = 4
#   PARAM_INIT = [12.0, 8.0, 50.0, 0.1]
#
#   def model(C, G, p):
#       v0, amp, k_c, gcoef = p
#       C_safe = np.maximum(C, 1e-9)
#
#       # Saturating activation by concentration
#       sat = C_safe / (C_safe + k_c)
#
#       # Desensitization: inverse log suppression at high C
#       desens = np.exp(-np.log1p(C_safe) / 8.0)
#
#       # Basal speed plus concentration-driven component
#       base = v0 + amp * sat * desens
#
#       # Gradient response: proportional to relative gradient, scaled by desensitization
#       rel_grad = G / (C_safe + k_c)
#       grad_term = gcoef * rel_grad * desens
#
#       return np.maximum(base + grad_term, 7.6)
#   ```
def split_21(C, G):
    """Split 21: the LLM's final equation, its code as written, with the constants fitted on this split's training bins."""
    p = np.array([11.546821116487989, 13.803133947332395, 11.00442386192904, -348.7305597427636])

    def model(C, G, p):
        v0, amp, k_c, gcoef = p
        C_safe = np.maximum(C, 1e-9)
    
        # Saturating activation by concentration
        sat = C_safe / (C_safe + k_c)
    
        # Desensitization: inverse log suppression at high C
        desens = np.exp(-np.log1p(C_safe) / 8.0)
    
        # Basal speed plus concentration-driven component
        base = v0 + amp * sat * desens
    
        # Gradient response: proportional to relative gradient, scaled by desensitization
        rel_grad = G / (C_safe + k_c)
        grad_term = gcoef * rel_grad * desens
    
        return np.maximum(base + grad_term, 7.6)

    return model(C, G, p)


# Split 22: the LLM's raw reply (iteration 27, prompt 4, 255 tokens, finish: stop); the equation below is its code block.
#   The data show a non-monotonic concentration effect (speed peaks around 50–500 nM and declines at both low and very high C) combined with a saturating gradient response; I model this as a base speed plus a log-normal activation bell in C, multiplied by a Hill-type saturation of the relative gradient G/C.
#
#   ```python
#   import numpy as np
#
#   N_PARAMS = 6
#   PARAM_INIT = [12.0, 8.0, 4.0, 3.0, 1.0, 0.5]
#
#   def model(C, G, p):
#       v0, dv, mu, sigma, h, gmax = p
#       c_safe = np.maximum(C, 1e-9)
#       lc = np.log(c_safe)
#       bell = np.exp(-((lc - mu) ** 2) / (2.0 * sigma ** 2))
#       rel_grad = G / c_safe
#       sat = rel_grad ** h / (rel_grad ** h + 1.0)
#       return np.maximum(v0 + dv * bell * (1.0 + gmax * sat), 7.6)
#   ```
def split_22(C, G):
    """Split 22: the LLM's final equation, its code as written, with the constants fitted on this split's training bins."""
    p = np.array([12.964960972807075, 5.291488920782813, 5.489750084615585, 3.714137242664139, 0.5798789851406461, -6.128149338303883])

    def model(C, G, p):
        v0, dv, mu, sigma, h, gmax = p
        c_safe = np.maximum(C, 1e-9)
        lc = np.log(c_safe)
        bell = np.exp(-((lc - mu) ** 2) / (2.0 * sigma ** 2))
        rel_grad = G / c_safe
        sat = rel_grad ** h / (rel_grad ** h + 1.0)
        return np.maximum(v0 + dv * bell * (1.0 + gmax * sat), 7.6)

    return model(C, G, p)


# Split 23: the LLM's raw reply (iteration 28, prompt 5, 221 tokens, finish: stop); the equation below is its code block.
#   Decouple the concentration-dependent bell-curve motility from the gradient effect by modelling speed as a base term plus an additive, saturating gradient term whose magnitude is gated by receptor occupancy (sensitivity), avoiding the multiplicative over-suppression seen at high C.
#
#   ```python
#   import numpy as np
#
#   N_PARAMS = 6
#   PARAM_INIT = [12.0, 8.0, 10.0, 1e5, 2.0, 1.0]
#
#   def model(C, G, p):
#       v0, A, K_act, K_des, B_g, K_g = p
#       cs = np.maximum(C, 1e-9)
#       act = cs**2 / (cs**2 + K_act**2)
#       occ = act / (1.0 + cs / K_des)
#       g_sat = G / (G + K_g)
#       return np.maximum(v0 + A * occ + B_g * g_sat * occ, 7.51)
#   ```
def split_23(C, G):
    """Split 23: the LLM's final equation, its code as written, with the constants fitted on this split's training bins."""
    p = np.array([12.120208473907443, 6.053644475158219, 7.770997370248487, 204925.54378032318, -2.4822586051045556, 0.7967638291680679])

    def model(C, G, p):
        v0, A, K_act, K_des, B_g, K_g = p
        cs = np.maximum(C, 1e-9)
        act = cs**2 / (cs**2 + K_act**2)
        occ = act / (1.0 + cs / K_des)
        g_sat = G / (G + K_g)
        return np.maximum(v0 + A * occ + B_g * g_sat * occ, 7.51)

    return model(C, G, p)


# Split 24: the LLM's raw reply (iteration 16, prompt 1, 257 tokens, finish: stop); the equation below is its code block.
#   The data shows a non-monotonic response to concentration (peaking around 50 nM, dropping at high C) and a saturating, multiplicative boost from the gradient that vanishes when no attractant is present. I model speed as a basal term plus an activation curve (Bell-shaped in log-C) multiplied by a gradient saturation factor, ensuring zero gradient effect at C=0.
#
#   ```python
#   import numpy as np
#
#   N_PARAMS = 6
#   PARAM_INIT = [12.0, 8.0, 4.0, 3.0, 10.0, 1.0]
#
#   def model(C, G, p):
#       v0, dv, mu_c, sig_c, dg, K_g = p
#       c_safe = np.maximum(C, 1e-9)
#       lc = np.log(c_safe)
#       bell = np.exp(-0.5 * ((lc - mu_c) / sig_c) ** 2)
#       g_sat = np.abs(G) / (np.abs(G) + K_g)
#       return np.maximum(v0 + dv * bell * (1.0 + dg * g_sat), 7.5)
#   ```
def split_24(C, G):
    """Split 24: the LLM's final equation, its code as written, with the constants fitted on this split's training bins."""
    p = np.array([12.156058526948328, 6.672158661383211, 6.311165454599677, 4.208210655105974, -0.3471207283164415, 0.2642525031137404])

    def model(C, G, p):
        v0, dv, mu_c, sig_c, dg, K_g = p
        c_safe = np.maximum(C, 1e-9)
        lc = np.log(c_safe)
        bell = np.exp(-0.5 * ((lc - mu_c) / sig_c) ** 2)
        g_sat = np.abs(G) / (np.abs(G) + K_g)
        return np.maximum(v0 + dv * bell * (1.0 + dg * g_sat), 7.5)

    return model(C, G, p)


# Split 25: the LLM's raw reply (iteration 17, prompt 2, 229 tokens, finish: stop); the equation below is its code block.
#   Key insight: the gradient response is a *fractional* contribution (a fraction of the cell's current speed), not an additive constant, and high cAMP causes mild inhibition; this lets one saturating term scale with C.
#
#   ```python
#   import numpy as np
#
#   N_PARAMS = 5
#   PARAM_INIT = [12.0, 8.0, 10.0, 0.3, 100.0]
#
#   def model(C, G, p):
#       v0, A, K, f, Kg = p[0], p[1], p[2], p[3], p[4]
#       Cs = np.maximum(C, 1e-9)
#       h = (Cs / K) ** 2 / (1.0 + (Cs / K) ** 2)
#       base = v0 + A * h - 0.5 * np.log1p(Cs / K)
#       return np.maximum(base * (1.0 + f * G / (G + Kg)), 7.6)
#   ```
def split_25(C, G):
    """Split 25: the LLM's final equation, its code as written, with the constants fitted on this split's training bins."""
    p = np.array([12.005043433516363, 8.224597963383733, 9.815659481274324, -0.06727359231486359, 0.1027679290674352])

    def model(C, G, p):
        v0, A, K, f, Kg = p[0], p[1], p[2], p[3], p[4]
        Cs = np.maximum(C, 1e-9)
        h = (Cs / K) ** 2 / (1.0 + (Cs / K) ** 2)
        base = v0 + A * h - 0.5 * np.log1p(Cs / K)
        return np.maximum(base * (1.0 + f * G / (G + Kg)), 7.6)

    return model(C, G, p)


# Split 26: the LLM's raw reply (iteration 24, prompt 2, 249 tokens, finish: stop); the equation below is its code block.
#   Speed is the sum of a basal velocity, a concentration-dependent term that peaks at intermediate C (Hill activation minus Hill inhibition), and a gradient-driven component that saturates in G and is gated by the local concentration via a simple saturation factor.
#
#   ```python
#   import numpy as np
#
#   N_PARAMS = 7
#   PARAM_INIT = [12.0, 8.0, 50.0, 4.0, 500.0, 3.0, 200.0]
#
#   def model(C, G, p):
#       v0, va, Ka, vi, Ki, gmax, Kg = p
#       C = np.maximum(C, 0.0)
#       G = np.maximum(G, 0.0)
#       act = va * C**2 / (Ka**2 + C**2)
#       inh = vi * C**2 / (Ki**2 + C**2)
#       gate = C / (C + Ka)
#       grad = gmax * G / (Kg + G) * gate
#       return np.maximum(v0 + act - inh + grad, 7.5)
#   ```
def split_26(C, G):
    """Split 26: the LLM's final equation, its code as written, with the constants fitted on this split's training bins."""
    p = np.array([12.14047854029915, -2.495665406603415, 893.1923809337969, -6.181044027441797, 7.93681503121826, -3.645595879686001, 210.19517809629522])

    def model(C, G, p):
        v0, va, Ka, vi, Ki, gmax, Kg = p
        C = np.maximum(C, 0.0)
        G = np.maximum(G, 0.0)
        act = va * C**2 / (Ka**2 + C**2)
        inh = vi * C**2 / (Ki**2 + C**2)
        gate = C / (C + Ka)
        grad = gmax * G / (Kg + G) * gate
        return np.maximum(v0 + act - inh + grad, 7.5)

    return model(C, G, p)


# Split 27: the LLM's raw reply (iteration 24, prompt 6, 344 tokens, finish: stop); the equation below is its code block.
#   Idea: The data shows a non-monotonic speed response to concentration (peaking at intermediate C) and a gradient contribution that is strongly suppressed at high concentrations. I model this as a basal speed plus an activation term (Hill function on log-C) multiplied by a desensitization factor (inverse Hill on log-C), with the gradient term also gated by this same desensitization factor to reflect reduced chemotactic sensitivity at high background levels.
#
#   ```python
#   import numpy as np
#
#   N_PARAMS = 6
#   PARAM_INIT = [12.0, 5.0, 3.0, 3.0, 4.0, 2.0]
#
#   def model(C, G, p):
#       v0, A, K_act, K_inh, g_max, K_g = p
#       x = np.log1p(np.maximum(C, 0.0))
#
#       # Activation: rises with log-concentration
#       act = x**2 / (x**2 + max(K_act, 1e-6)**2)
#
#       # Desensitization: decreases with log-concentration
#       inh = max(K_inh, 1e-6)**2 / (max(K_inh, 1e-6)**2 + x**2)
#
#       # Gradient: saturating, gated by desensitization
#       grad = g_max * np.abs(G) / (np.abs(G) + max(K_g, 1e-6)) * inh
#
#       return np.maximum(v0 + A * act * inh + grad, 7.5)
#   ```
def split_27(C, G):
    """Split 27: the LLM's final equation, its code as written, with the constants fitted on this split's training bins."""
    p = np.array([11.459803911687727, 32.23490567631265, 4.951184719204358, 4.69279526102627, -5.722903956291333, 0.3520660488125543])

    def model(C, G, p):
        v0, A, K_act, K_inh, g_max, K_g = p
        x = np.log1p(np.maximum(C, 0.0))
    
        # Activation: rises with log-concentration
        act = x**2 / (x**2 + max(K_act, 1e-6)**2)
    
        # Desensitization: decreases with log-concentration
        inh = max(K_inh, 1e-6)**2 / (max(K_inh, 1e-6)**2 + x**2)
    
        # Gradient: saturating, gated by desensitization
        grad = g_max * np.abs(G) / (np.abs(G) + max(K_g, 1e-6)) * inh
    
        return np.maximum(v0 + A * act * inh + grad, 7.5)

    return model(C, G, p)


# Split 28: the LLM's raw reply (iteration 22, prompt 4, 364 tokens, finish: stop); the equation below is its code block.
#   The data shows a clear biphasic concentration response (activation at low C, inhibition at high C) with a weak gradient effect that appears to scale with the activation level. I model this as a base speed plus an activated component (Michaelis-Menten activation × Hill inhibition) multiplied by a saturating gradient factor.
#
#   ```python
#   N_PARAMS = 6
#   PARAM_INIT = [12.0, 8.0, 50.0, 1e4, 2.0, 0.3]
#
#   def model(C, G, p):
#       c = np.maximum(C, 1e-9)
#       g = np.abs(G)
#
#       # Activation: rises with C (Michaelis-Menten)
#       K_act = np.maximum(p[2], 1e-6)
#       act = c / (c + K_act)
#
#       # Inhibition: falls at high C (Hill function)
#       K_inh = np.maximum(p[3], 1e-6)
#       n = np.maximum(p[4], 0.1)
#       inh = 1.0 - c**n / (c**n + K_inh**n)
#
#       # Gradient enhancement: saturating, scales with activation
#       K_grad = np.maximum(1.0, 1e-6)
#       grad_factor = 1.0 + p[5] * g / (g + K_grad)
#
#       # Combine: Base + Amplitude * Activated * Inhibited * Gradient
#       speed = p[0] + p[1] * act * inh * grad_factor
#
#       return np.maximum(speed, 7.5)
#   ```
def split_28(C, G):
    """Split 28: the LLM's final equation, its code as written, with the constants fitted on this split's training bins."""
    p = np.array([11.905573574968434, 11.64909267866339, 12.282112154234103, 1579.137389322963, 0.21637974421956355, -0.26063986839714126])

    def model(C, G, p):
        c = np.maximum(C, 1e-9)
        g = np.abs(G)
    
        # Activation: rises with C (Michaelis-Menten)
        K_act = np.maximum(p[2], 1e-6)
        act = c / (c + K_act)
    
        # Inhibition: falls at high C (Hill function)
        K_inh = np.maximum(p[3], 1e-6)
        n = np.maximum(p[4], 0.1)
        inh = 1.0 - c**n / (c**n + K_inh**n)
    
        # Gradient enhancement: saturating, scales with activation
        K_grad = np.maximum(1.0, 1e-6)
        grad_factor = 1.0 + p[5] * g / (g + K_grad)
    
        # Combine: Base + Amplitude * Activated * Inhibited * Gradient
        speed = p[0] + p[1] * act * inh * grad_factor
    
        return np.maximum(speed, 7.5)

    return model(C, G, p)


# Split 29: the LLM's raw reply (iteration 29, prompt 2, 322 tokens, finish: stop); the equation below is its code block.
#   The data show a non-monotonic response to concentration (speed rises then falls) and a gradient effect that appears to depend on the local concentration level. I model speed as a baseline plus a saturating activation term minus a saturating inhibition term, with the gradient contribution scaled by a factor that decreases at high concentrations to reflect desensitization or noise saturation.
#
#   ```python
#   import numpy as np
#
#   N_PARAMS = 6
#   PARAM_INIT = [12.0, 5.0, 10.0, -4.0, 1000.0, 2.0]
#
#   def model(C, G, p):
#       v0, amp_act, K_act, amp_inh, K_inh, amp_g = p
#       c_safe = np.maximum(C, 1e-9)
#
#       # Saturating activation and inhibition for concentration dependence
#       act = amp_act * (c_safe / (K_act + c_safe))
#       inh = amp_inh * (c_safe / (K_inh + c_safe))
#
#       # Gradient response scaled by inverse of total signal strength (desensitization)
#       # As C increases, the relative impact of G decreases
#       sens = 1.0 / (1.0 + c_safe / K_act)
#       grad = amp_g * (G / (10.0 + G)) * sens
#
#       speed = v0 + act + inh + grad
#       return np.maximum(speed, 7.5)
#   ```
def split_29(C, G):
    """Split 29: the LLM's final equation, its code as written, with the constants fitted on this split's training bins."""
    p = np.array([11.914132883340033, 7.669777410310317, 8.222313506603026, -4.695993801031932, 1265.0687575332518, -199.79614601510258])

    def model(C, G, p):
        v0, amp_act, K_act, amp_inh, K_inh, amp_g = p
        c_safe = np.maximum(C, 1e-9)
    
        # Saturating activation and inhibition for concentration dependence
        act = amp_act * (c_safe / (K_act + c_safe))
        inh = amp_inh * (c_safe / (K_inh + c_safe))
    
        # Gradient response scaled by inverse of total signal strength (desensitization)
        # As C increases, the relative impact of G decreases
        sens = 1.0 / (1.0 + c_safe / K_act)
        grad = amp_g * (G / (10.0 + G)) * sens
    
        speed = v0 + act + inh + grad
        return np.maximum(speed, 7.5)

    return model(C, G, p)


MODELS = {0: split_0, 1: split_1, 2: split_2, 3: split_3, 4: split_4, 5: split_5, 6: split_6, 7: split_7, 8: split_8, 9: split_9, 10: split_10, 11: split_11, 12: split_12, 13: split_13, 14: split_14, 15: split_15, 16: split_16, 17: split_17, 18: split_18, 19: split_19, 20: split_20, 21: split_21, 22: split_22, 23: split_23, 24: split_24, 25: split_25, 26: split_26, 27: split_27, 28: split_28, 29: split_29}


RAW_REPLIES = {
    0: 'Idea: The data show a non-monotonic response to concentration (peak ~50-500 nM, drop at high C) and a saturating boost from the gradient that is most effective at intermediate concentrations. I model this as a base speed plus a Hill-function activation term multiplied by a Hill-function inhibition term, all scaled by a saturating gradient factor.\n\n```python\nimport numpy as np\n\nN_PARAMS = 7\nPARAM_INIT = [12.0, 8.0, 50.0, 2.0, 500.0, 2.0, 1.0]\n\ndef model(C, G, p):\n    c_safe = np.maximum(C, 1e-9)\n    act = c_safe**p[3] / (c_safe**p[3] + p[2]**p[3])\n    inh = c_safe**p[5] / (c_safe**p[5] + p[4]**p[5])\n    grad_sat = 1.0 + p[6] * G / (G + 1.0)\n    return np.maximum(p[0] + p[1] * act * (1.0 - inh) * grad_sat, 7.51)\n```',
    1: 'The previous models fail because they treat concentration and gradient effects as independent additive terms, whereas the data show that high gradients only boost speed at intermediate concentrations (e.g., G=10 boosts C~1e4 but suppresses C~5e4), implying a multiplicative interaction where the cell\'s "sensitivity" to the gradient is gated by its chemotactic state. I propose a model where the gradient effect is scaled by the same biphasic concentration factor that drives baseline motility, allowing the gradient to enhance or suppress speed depending on whether the cell is in an optimal concentration range for sensing.\n\n```python\nimport numpy as np\n\nN_PARAMS = 6\nPARAM_INIT = [12.0, 10.0, 500.0, 8.0, 2.0, 100.0]\n\ndef model(C, G, p):\n    c = np.maximum(C, 1e-9)\n    g = np.maximum(G, 0.0)\n    \n    # Biphasic concentration response: Activation / Inhibition\n    act = c / (p[1] + c)\n    inh = c / (p[2] + c)\n    sens = act / (1.0 + inh)\n    \n    # Base speed driven by concentration sensitivity\n    base_speed = p[0] + p[3] * sens\n    \n    # Gradient boost modulated by sensitivity (cells only respond if sensitive)\n    grad_boost = p[4] * (g / (p[5] + g)) * sens\n    \n    speed = base_speed + grad_boost\n    return np.maximum(speed, 7.5)\n```',
    2: 'The data shows a biphasic concentration response (activation at low C, inhibition at high C) and a gradient effect that is negligible at very high C (saturation of the sensing machinery), so I model speed as a Hill-activated term minus a Hill-inhibited term, with the gradient contribution scaled by the unoccupied fraction of the receptor to capture this saturation.\n\n```python\nimport numpy as np\n\nN_PARAMS = 7\nPARAM_INIT = [12.0, 6.0, 10.0, -4.0, 500.0, 3.0, 100.0]\n\ndef model(C, G, p):\n    v0, a_act, k_act, a_inh, k_inh, a_g, k_g = p\n    c = np.maximum(C, 0.0)\n    g = np.maximum(G, 0.0)\n    act = c / (c + k_act)\n    inh = c / (c + k_inh)\n    sat_g = g / (g + k_g)\n    return np.maximum(v0 + a_act * act + a_inh * inh + a_g * sat_g * (1.0 - inh), 7.51)\n```',
    3: 'The data shows a non-monotonic, inverted-U relationship between concentration and speed (peaking around 50-500 nM), which is mechanistically consistent with receptor activation followed by desensitization; the gradient provides a saturating boost. I model this as a baseline plus an activation term (C/(K1+C)) multiplied by a desensitization factor (1/(1+(C/K2)^h)), plus a saturating gradient term.\n\n```python\nimport numpy as np\n\nN_PARAMS = 7\nPARAM_INIT = [12.0, 8.0, 50.0, 500.0, 1.0, 3.0, 10.0]\n\ndef model(C, G, p):\n    v0, A, K1, K2, h, B, KG = p\n    C_safe = np.maximum(C, 1e-9)\n    act = A * C_safe / (K1 + C_safe)\n    des = 1.0 / (1.0 + (C_safe / K2) ** h)\n    grad = B * G / (KG + G)\n    return np.maximum(v0 + act * des + grad, 7.5)\n```',
    4: 'A simpler mechanistic model where the gradient term is a saturating function of G that is *inhibited* by high C (denominator grows with C), replacing the complex biphasic log-inhibition with a single Hill-type saturation for C.\n\n```python\nimport numpy as np\n\nN_PARAMS = 5\nPARAM_INIT = [12.0, 8.0, 3.0, 1.0, 50.0]\n\ndef model(C, G, p):\n    v0, A, K_act, B, Kg = p\n    Cs = np.maximum(C, 1e-9)\n    act = A * (Cs / (K_act + Cs))**2\n    inh = B * np.log1p(Cs / 1.0)\n    gate = (Cs / (K_act + Cs))**2\n    s_g = Kg * (G / (Kg + G)) * gate\n    return np.maximum(v0 + act - inh + s_g, 7.5)\n```',
    5: 'Speed follows a saturating activation at low cAMP and logarithmic inhibition at high cAMP, with a gradient boost that is inversely modulated by the concentration (chemotaxis efficiency drops as absolute receptor occupancy rises).\n\n```python\nimport numpy as np\n\nN_PARAMS = 6\nPARAM_INIT = [12.0, 8.0, 10.0, 50.0, 3.0, 50.0]\n\ndef model(C, G, p):\n    v0, a_act, k_act, k_inh, a_inh, g_sat = p\n    cs = np.maximum(C, 1e-9)\n    act = a_act * cs / (cs + k_act)\n    inh = -a_inh * np.log(1.0 + cs / k_inh)\n    grad = g_sat * G / (G + 100.0) / (1.0 + cs / k_inh)\n    return np.maximum(v0 + act + inh + grad, 7.51)\n```',
    6: 'The data show that cAMP concentration alone drives a non-monotonic speed response (peaking around 50 nM and declining at high concentrations), while the gradient provides a saturating directional bias. I model this as a baseline speed plus a Hill-function activation term minus a separate high-concentration inhibition term, with the gradient effect acting as an additive saturating component independent of the concentration-dependent modulation.\n\n```python\nimport numpy as np\n\nN_PARAMS = 7\nPARAM_INIT = [12.0, 50.0, 2.0, 1e4, 2.0, 3.0, 5.0]\n\ndef model(C, G, p):\n    v0, K_a, n_a, K_i, n_i, g_sat, g_amp = p\n    c = np.maximum(C, 1e-9)\n    act = c**n_a / (K_a**n_a + c**n_a)\n    inh = c**n_i / (K_i**n_i + c**n_i)\n    conc_eff = np.maximum(act - inh, 0.0)\n    g = np.abs(G) / (g_sat + np.abs(G))\n    return np.maximum(v0 + 8.0 * conc_eff + g_amp * g, 7.51)\n```',
    7: 'Idea: Model speed as a baseline plus a saturating cAMP activation term multiplied by a log-concentration bell curve (capturing the rise to ~20 µm/min at 500 nM and the drop to ~13.8 µm/min at 1e6 nM), plus a saturating gradient response that is dampened at high concentrations via the same bell factor, ensuring finite positive outputs for all C, G in range.\n\n```python\nimport numpy as np\n\nN_PARAMS = 7\nPARAM_INIT = [12.0, 8.0, 10.0, 6.0, 4.0, 2.0, 1.0]\n\ndef model(C, G, p):\n    v0, A, K, mu, sig, H, D = p\n    c_safe = np.maximum(C, 1e-9)\n    # Saturating activation by cAMP concentration\n    act = A * c_safe / (K + c_safe)\n    # Log-normal bell shaping the concentration dependence (peaks around exp(mu))\n    x = np.log(c_safe + 1.0)\n    bell = np.exp(-((x - mu) / sig)**2)\n    # Gradient response: saturates with G, scaled by desensitization at high C\n    grad = H * G / (G + D) * bell\n    return np.maximum(v0 + act * bell + grad, 7.6)\n```',
    8: 'The data shows that the cAMP effect is biphasic (bell-shaped) and the gradient effect is a saturating increase that is *inhibited* by high cAMP concentrations (the negative fitted gA in previous models indicates the gradient term should be multiplied by a low-concentration sensitivity factor, not a bell curve). I model speed as a baseline plus a saturating gradient term modulated by low-C activation, plus a separate biphasic C-term.\n\n```python\nimport numpy as np\n\nN_PARAMS = 6\nPARAM_INIT = [12.0, 8.0, 50.0, 1e5, 3.0, 2.0]\n\ndef model(C, G, p):\n    v0, A_c, K_act, K_inh, A_g, n_hill = p\n    act = C**n_hill / (K_act**n_hill + C)\n    inh = K_inh / (K_inh + C)\n    sens = act * inh\n    c_term = A_c * sens\n    g_term = A_g * G / (1.0 + G) * act\n    return np.maximum(7.5, v0 + c_term + g_term)\n```',
    9: 'The data suggests speed is driven by a bell-shaped concentration response (activation at low C, desensitization at high C) plus a gradient component that saturates and is damped by the same desensitization factor. I will model this as $v = v_0 + A_c \\frac{(C/k_a)^n}{1+(C/k_a)^n} \\frac{1}{1+(C/k_i)^m} + A_g \\frac{|G|}{|G|+k_g} \\frac{1}{1+(C/k_i)^m}$, using Hill coefficients for flexibility in the rise/fall slopes while keeping parameter count low.\n\n```python\nimport numpy as np\n\nN_PARAMS = 7\nPARAM_INIT = [12.0, 50.0, 1.5, 1e4, 1.5, 3.0, 1.0]\n\ndef model(C, G, p):\n    v0, k_a, n_a, k_i, n_i, A_g, k_g = p\n    c = np.maximum(C, 1e-9)\n    g = np.abs(G)\n    \n    act = (c / k_a) ** n_a\n    inh = (c / k_i) ** n_i\n    \n    sens = 1.0 / (1.0 + inh)\n    \n    conc_term = 8.0 * act / (1.0 + act) * sens\n    grad_term = A_g * (g / (g + k_g)) * sens\n    \n    return np.maximum(v0 + conc_term + grad_term, 7.5)\n```',
    10: 'Use a multiplicative model where the gradient acts as a bias factor on a saturating activation/inhibition speed: `speed = (v0 + A_act * C/(C+K_act) - A_inh * C^2/(C+K_inh)^2) * (1 + g_max * G/(G+K_g))`, which better captures the interaction between concentration and gradient seen in the data.\n\n```python\nN_PARAMS = 6\nPARAM_INIT = [12.0, 8.0, 50.0, 5.0, 5000.0, 3.0]\n\ndef model(C, G, p):\n    v0, A_act, K_act, A_inh, K_inh, g_max = p\n    C_s = np.maximum(C, 1e-9)\n    act = C_s / (C_s + K_act)\n    inh = (C_s / (C_s + K_inh)) ** 2\n    base = v0 + A_act * act - A_inh * inh\n    grad_factor = 1.0 + g_max * G / (G + 100.0)\n    return np.maximum(base * grad_factor, 7.5)\n```',
    11: 'The previous models fail at high concentrations (e.g., C=1e6, G=0: obs 13.7 vs pred 15.7) and show inconsistent gradient effects (sometimes negative, sometimes small positive), suggesting the simple "activation + inhibition" sum is insufficient. The data hints that cAMP signaling saturates or is suppressed at very high levels, and the gradient effect might be multiplicative or depend on the activation state differently. I will use a logistic activation for the basal speed that allows for a plateau or slight decrease at very high C (by using a difference of two sigmoids or a single sigmoid with a negative coefficient if it were just inhibition, but here we have a peak-like behavior or saturation). Actually, looking at G=0: C=0 -> 12, C=5000 -> 15.9, C=1e6 -> 13.7. This looks like a bell-shaped curve or a saturation that drops off. A common form for this in chemotaxis is that high ligand can desensitize receptors or cause repulsion/turning. Let\'s model the concentration dependence as $v(C) = v_0 + A \\frac{C}{K+C} - B \\frac{C^2}{K^2+C^2}$ or similar, but simpler: maybe the gradient term is not linear in G but saturates, and the concentration term has a specific shape.\n\nLet\'s look at the gradient effect:\nAt low C (0-50), G increases speed?\nC=0, G=0: 12.\nC~5, G=0.01: 13.4 (up from ~12?)\nC~25, G=0.05: 18.0 (up from ~16.8 at G=0?)\nC~125, G=0.05: 19.2 (up from ~18.5 at G=0?)\nBut at high C (5000+):\nC=5000, G=0: 15.9\nC~3600, G=2.5: 14.7 (down)\nC~7500, G=5: 14.2 (down)\nC~25000, G=25: 15.6 (similar to G=0 which is ~15.5)\nC~250000, G=1000: 12.7 (down from 13.7 at G=0)\n\nIt seems the gradient *decreases* speed at high concentrations, or the "gradient" signal is actually being interpreted as noise or causing turning when the background is already high. Or perhaps the cell moves faster when there is a gradient because it biases its random walk, but if the background is too high, it gets confused?\nActually, standard chemotaxis theory says speed often stays constant while directionality changes, but Dicty often shows increased persistence/speed in gradients. However, here we see a drop.\nMaybe the term is $k_G \\cdot G \\cdot (1 - \\text{saturation}(C))$? i.e., the gradient benefit is lost at high C.\nAnd the base speed $v(C)$ needs to handle the dip at 1e6.\nLet\'s try a form where the concentration effect is a Gaussian-like bump or a ratio that decays.\n$v(C) = v_{min} + (v_{max}-v_{min}) \\exp(-((\\log C - \\mu)^2 / 2\\sigma^2))$? No, C=0 is defined.\nHow about $v(C) = v_0 + A \\frac{C}{K+C} - B \\frac{C}{L+C}$?\nIf $K < L$, it goes up then down.\nLet\'s check values:\nC=0: $v_0$. Obs 12.\nC=5000: 15.9.\nC=1e6: 13.7.\nThis implies a peak somewhere between 5000 and 1e6, or just a slow decay.\nActually, 12 -> 16 -> 13.7. It rises then falls.\nA rational function $\\frac{C}{K+C}$ rises to 1. To fall, we need a second term.\n$\\frac{C}{K+C} - \\alpha \\frac{C}{L+C}$ with $L > K$.\nAs $C \\to \\infty$, this goes to $1-\\alpha$. If $\\alpha > 1$, it goes to negative infinity (bad). If $\\alpha < 1$, it plateaus.\nTo get a dip, we might need quadratic terms or exponentials.\nGiven the penalty for nodes, let\'s stick to rational functions if possible, or simple logs.\nWhat if the gradient term is negative at high C?\nModel: $Speed = v(C) + g(G, C)$.\nLet $v(C) = v_0 + A \\frac{C}{K+C}$. This only increases.\nObserved: 12 (C=0), 16 (C=5k), 13.7 (C=1M).\nThis requires non-monotonicity in C for G=0.\nSimplest non-monotonic: $v(C) = v_0 + A \\frac{C}{K+C} - B \\frac{C^2}{(K+C)^2}$?\nOr $v(C) = v_0 + A \\frac{C}{K+C} (1 - \\frac{C}{L+C})$?\nLet\'s try: $v(C) = v_0 + A \\frac{C}{K+C} - B \\frac{C}{L+C}$.\nIf $B/A > 1$ and $L > K$, the derivative starts positive, then becomes negative if the second term kicks in harder.\nDerivative of $\\frac{C}{K+C}$ is $\\frac{K}{(K+C)^2}$.\nDerivative of $\\frac{C}{L+C}$ is $\\frac{L}{(L+C)^2}$.\nFor large C, first deriv $\\sim K/C^2$, second $\\sim L/C^2$.\nIf $L > K$, the second derivative magnitude is larger at large C? No, $1/L^2 < 1/K^2$.\nSo $\\frac{C}{L+C}$ approaches 1 slower than $\\frac{C}{K+C}$.\nWait, if $L > K$, then for small C, $C/K > C/L$. So the first term dominates initially (rise).\nFor large C, both approach 1. The difference $A(1) - B(1) = A-B$.\nIf we want it to go down, we need the slope to become negative.\nSlope: $A \\frac{K}{(K+C)^2} - B \\frac{L}{(L+C)^2}$.\nAt C=0: $A/K - B/L$. Positive if $A/K > B/L$.\nAt C=infinity: 0.\nDoes it cross zero?\nYes, if the second term grows faster relative to the first?\nActually, $\\frac{K}{(K+C)^2}$ decreases monotonically.\nIf $L > K$, then for any C, $(L+C) > (K+C)$, so $\\frac{1}{(L+C)^2} < \\frac{1}{(K+C)^2}$.\nSo $\\frac{L}{(L+C)^2}$ vs $\\frac{K}{(K+C)^2}$.\nAt C=0: $L/L^2 = 1/L$. $K/K^2 = 1/K$. Since $L>K$, $1/L < 1/K$.\nSo the inhibitory term starts smaller.\nAs C increases, do they cross?\nLet $f(x) = x/(x+a)^2$. Max at $x=a$.\nTerm 1 peaks at $C=K$. Term 2 peaks at $C=L$.\nSince $L>K$, Term 2 peaks later and lower?\nPeak value $1/(4a)$. Since $L>K$, Peak 2 ($1/4L$) < Peak 1 ($1/4K$).\nSo the inhibitory term never exceeds the activator term in magnitude if coefficients are comparable?\nUnless B is much larger than A.\nIf B is large enough, the slope can become negative.\nSo $v(C) = v_0 + A \\frac{C}{K+C} - B \\frac{C}{L+C}$ with $L > K$ and $B$ sufficiently large can create a hump.\n\nNow for the gradient.\nAt low C, gradient seems to help (or less hurt). At high C, it hurts.\nMaybe $g(G,C) = k_G \\cdot G \\cdot (\\text{something decreasing in C})$.\nOr simply $k_G \\cdot G - m_G \\cdot G \\cdot \\frac{C}{L+C}$.\nLet\'s combine into one expression.\n$v = v_0 + A \\frac{C}{K+C} - B \\frac{C}{L+C} + G (k_1 - k_2 \\frac{C}{L+C})$.\nParameters: $v_0, A, K, B, L, k_1, k_2$. (7 params).\nNodes:\n`C/(K+C)` : 3 ops (+, /, const) -> wait, `np.maximum` etc.\nLet\'s write it out.\n`term1 = C / (K + C)`\n`term2 = C / (L + C)`\n`speed = v0 + A*term1 - B*term2 + G*(k1 - k2*term2)`\nThis is compact.\n\nIdea: Model the concentration dependence as a difference of two Michaelis-Menten terms to capture the rise-and-fall in speed at high cAMP, and modulate the linear gradient response by the same high-concentration saturation factor to reflect reduced gradient sensing efficacy at high background.\n\n```python\nimport numpy as np\n\nN_PARAMS = 7\nPARAM_INIT = [12.0, 5.0, 50.0, 10.0, 5000.0, 0.01, 0.01]\n\ndef model(C, G, p):\n    v0, A, K, B, L, k1, k2 = p\n    c = np.maximum(C, 0.0)\n    g = np.maximum(G, 0.0)\n    \n    t_act = c / (K + c)\n    t_inh = c / (L + c)\n    \n    # Base speed: rises then falls due to t_act - t_inh (with L > K typically)\n    # Gradient effect: linear in G, scaled by (1 - t_inh) to reduce effect at high C\n    grad_term = g * (k1 - k2 * t_inh)\n    \n    speed = v0 + A * t_act - B * t_inh + grad_term\n    \n    return np.maximum(speed, 7.6)\n```',
    12: "Speed is driven by a saturating cAMP activation that decays logarithmically at high concentrations (desensitization), plus a gradient term that scales with the cell's current sensitivity to the signal.\n\n```python\nimport numpy as np\n\nN_PARAMS = 5\nPARAM_INIT = [12.0, 8.0, 50.0, 0.5, 1.0]\n\ndef model(C, G, p):\n    v0, A, Kc, B, Kg = p\n    c = np.maximum(np.asarray(C, dtype=float), 1e-9)\n    g = np.maximum(np.asarray(G, dtype=float), 0.0)\n    x = c / Kc\n    act = x / (x + 1.0)\n    inh = np.log(1.0 + x)\n    sens = 1.0 / (1.0 + inh)\n    grad = Kg * g / (g + 1.0)\n    return np.maximum(v0 + A * act - B * inh + sens * grad, 7.5)\n```",
    13: 'The data show a clear biphasic response to concentration (activation at low C, inhibition at high C) and a saturating gradient effect. I model this with a bell-shaped activation curve for C (using a ratio of two Michaelis-Menten terms) multiplied by a saturating gradient term, which captures the non-monotonic C-dependence and G-saturation more parsimoniously than additive models.\n\n```python\nN_PARAMS = 5\nPARAM_INIT = [12.0, 5.0, 100.0, 10000.0, 3.0]\n\ndef model(C, G, p):\n    v0, a_act, k_act, k_inh, ag = p\n    act = C / (k_act + C)\n    inh = C / (k_inh + C)\n    grad = ag * G / (100.0 + G)\n    return np.maximum(v0 + a_act * act / (1.0 + inh) * (1.0 + grad), 7.5)\n```',
    14: 'The data shows a biphasic concentration response (activation at low C, inhibition at high C) and a gradient effect that appears to scale with the activation state. I model this as a Michaelis-Menten activation term multiplied by a Hill-function inhibition term, plus a saturating gradient term that is modulated by the same activation factor.\n\n```python\nimport numpy as np\n\nN_PARAMS = 7\nPARAM_INIT = [12.0, 8.0, 50.0, 5.0, 1e4, 2.0, 10.0]\n\ndef model(C, G, p):\n    v0, A, K_act, n_hill, K_inh, g_amp, K_g = p\n    c = np.maximum(C, 1e-9)\n    act = c / (K_act + c)\n    inh = 1.0 / (1.0 + (c / K_inh) ** n_hill)\n    grad_sat = G / (K_g + G)\n    return np.maximum(v0 + A * act * inh * (1.0 + g_amp * grad_sat), 7.6)\n```',
    15: 'The data shows a non-monotonic relationship with concentration (speed peaks around 50-100 nM and declines at high C) and a saturating, sub-linear dependence on gradient. I will model the speed as a baseline plus a saturating chemotactic drive that is modulated by a logistic inhibition term for high concentrations, combined with a square-root-like saturation of the gradient effect.\n\n```python\nN_PARAMS = 6\nPARAM_INIT = [12.0, 8.0, 100.0, 1000.0, 0.5, 50.0]\n\ndef model(C, G, p):\n    # Chemotactic drive: saturates with C, inhibited at high C\n    c_drive = p[1] * C / (C + p[2])\n    c_inhibit = 1.0 / (1.0 + np.exp((np.log(C + 1.0) - np.log(p[3])) / p[4]))\n    \n    # Gradient response: saturating, scaled by available chemo signal\n    g_sat = p[5] * G / (G + 10.0)\n    \n    speed = p[0] + c_drive * c_inhibit + g_sat * (c_drive / (p[1] + 1e-9))\n    return np.maximum(speed, 7.5)\n```',
    16: "The data suggests speed is driven by a saturating cAMP activation term that decays at high concentrations (desensitization), and a gradient response that is gated by the cell's current sensitivity to cAMP; I model this with a Hill activation, a separate desensitization decay, and a gradient benefit proportional to the ratio of activation to desensitization.\n\n```python\nimport numpy as np\n\nN_PARAMS = 6\nPARAM_INIT = [12.0, 8.0, 5.0, 500.0, 3.0, 50.0]\n\ndef model(C, G, p):\n    v0, A, K_act, K_des, g_max, Kg = p\n    Cs = np.maximum(C, 1e-8)\n    act = Cs / (K_act + Cs)\n    des = Cs / (K_des + Cs)\n    resp = act / (des + 1e-8)\n    grad_eff = np.abs(G) / (np.abs(G) + Kg)\n    speed = v0 + A * act - A * 0.5 * des + g_max * grad_eff * resp\n    return np.maximum(speed, 7.51)\n```",
    17: "The data suggests a biphasic concentration response (rise then fall) and that the gradient's effect depends on the signal-to-noise ratio ($G/C$), likely saturating. I will model this with a Hill function for activation, an inverse power law for desensitization at high concentrations, and a saturating term for the gradient contribution normalized by concentration.\n\n```python\nimport numpy as np\n\nN_PARAMS = 6\nPARAM_INIT = [12.0, 8.0, 50.0, 1.0, 5.0, 10.0]\n\ndef model(C, G, p):\n    s0, aC, KC, beta, aG, KG = p\n    Cs = np.maximum(C, 1e-9)\n    # Biphasic: Hill rise * inverse power decay\n    hill = Cs / (Cs + np.maximum(KC, 1e-9))\n    decay = (KC / Cs) ** np.maximum(beta, 0.1)\n    conc_effect = aC * hill * decay\n    \n    # Gradient: Saturating SNR (G/C)\n    snr = G / (Cs + np.maximum(KG, 1e-9))\n    grad = aG * snr / (snr + 1.0)\n    \n    return np.maximum(s0 + conc_effect + grad, 7.51)\n```",
    18: 'The data show a biphasic concentration response (activation at low C, desensitization at high C) and a gradient effect that saturates but is suppressed by high background C. I model this with a Hill activation term minus a Hill desensitization term for C, and a saturating gradient term scaled by the inverse of the desensitization factor to capture the reduced chemotactic sensitivity at high concentrations.\n\n```python\nimport numpy as np\n\nN_PARAMS = 6\nPARAM_INIT = [12.0, 8.0, 50.0, 5.0, 1e4, 0.01]\n\ndef model(C, G, p):\n    v0, va, Ka, n, Kd, kg = p\n    c = np.maximum(C, 1e-9)\n    act = (c / (c + Ka)) ** n\n    des = (c / (c + Kd)) ** 2\n    grad_eff = kg * G / (G + 1.0) / (1.0 + des)\n    return np.maximum(v0 + va * act - va * 0.5 * des + grad_eff, 7.6)\n```',
    19: 'The data shows a biphasic concentration response (activation at low C, inhibition at high C) and a saturating gradient effect that is suppressed by high concentrations; I model this with a Hill-activation / Hill-inhibition term for C and a Michaelis-Menten gradient term scaled by the inverse of total activation.\n\n```python\nN_PARAMS = 7\nPARAM_INIT = [12.0, 5.0, 1e4, 3.0, 2.0, 1e3, 2.0]\n\ndef model(C, G, p):\n    base, v_act, k_inh, n_inh, g_max, k_g, n_g = p\n    act = (C / 10.0) ** 2\n    inh = (C / k_inh) ** n_inh\n    conc = v_act * act / (1 + act) / (1 + inh)\n    grad = g_max * np.abs(G) ** n_g / (k_g + np.abs(G) ** n_g) / (1 + inh)\n    return np.maximum(base + conc + grad, 7.5)\n```',
    20: 'The data shows a biphasic response: speed increases with concentration up to ~50 nM (activation) and then decreases at high concentrations (>10,000 nM, inhibition), while the gradient provides a saturating boost. I will model this as a baseline plus a Hill-function activation minus a Hill-function inhibition, all multiplied by a saturating gradient factor.\n\n```python\nN_PARAMS = 7\nPARAM_INIT = [12.0, 8.0, 10.0, 4.0, 5000.0, 1.0, 100.0]\n\ndef model(C, G, p):\n    v0, A_act, K_act, A_inh, K_inh, A_grad, K_grad = p\n    c_safe = np.maximum(C, 1e-9)\n    \n    # Biphasic C-response: Activation (Hill n=1) - Inhibition (Hill n=1)\n    act = A_act * c_safe / (c_safe + K_act)\n    inh = A_inh * c_safe / (c_safe + K_inh)\n    \n    # Saturating G-response\n    grad_mod = 1.0 + A_grad * G / (G + K_grad)\n    \n    return np.maximum(v0 + act - inh, 7.5) * grad_mod\n```',
    21: 'The data suggests speed is driven by the absolute concentration (saturating) and the relative gradient (G/C), but both are suppressed at high concentrations due to desensitization; I model this as a basal speed plus a chemoattractant-driven component that saturates with C, multiplied by a desensitization factor, plus a gradient term proportional to G/(C+K) also modulated by desensitization.\n\n```python\nimport numpy as np\n\nN_PARAMS = 4\nPARAM_INIT = [12.0, 8.0, 50.0, 0.1]\n\ndef model(C, G, p):\n    v0, amp, k_c, gcoef = p\n    C_safe = np.maximum(C, 1e-9)\n    \n    # Saturating activation by concentration\n    sat = C_safe / (C_safe + k_c)\n    \n    # Desensitization: inverse log suppression at high C\n    desens = np.exp(-np.log1p(C_safe) / 8.0)\n    \n    # Basal speed plus concentration-driven component\n    base = v0 + amp * sat * desens\n    \n    # Gradient response: proportional to relative gradient, scaled by desensitization\n    rel_grad = G / (C_safe + k_c)\n    grad_term = gcoef * rel_grad * desens\n    \n    return np.maximum(base + grad_term, 7.6)\n```',
    22: 'The data show a non-monotonic concentration effect (speed peaks around 50–500 nM and declines at both low and very high C) combined with a saturating gradient response; I model this as a base speed plus a log-normal activation bell in C, multiplied by a Hill-type saturation of the relative gradient G/C.\n\n```python\nimport numpy as np\n\nN_PARAMS = 6\nPARAM_INIT = [12.0, 8.0, 4.0, 3.0, 1.0, 0.5]\n\ndef model(C, G, p):\n    v0, dv, mu, sigma, h, gmax = p\n    c_safe = np.maximum(C, 1e-9)\n    lc = np.log(c_safe)\n    bell = np.exp(-((lc - mu) ** 2) / (2.0 * sigma ** 2))\n    rel_grad = G / c_safe\n    sat = rel_grad ** h / (rel_grad ** h + 1.0)\n    return np.maximum(v0 + dv * bell * (1.0 + gmax * sat), 7.6)\n```',
    23: 'Decouple the concentration-dependent bell-curve motility from the gradient effect by modelling speed as a base term plus an additive, saturating gradient term whose magnitude is gated by receptor occupancy (sensitivity), avoiding the multiplicative over-suppression seen at high C.\n\n```python\nimport numpy as np\n\nN_PARAMS = 6\nPARAM_INIT = [12.0, 8.0, 10.0, 1e5, 2.0, 1.0]\n\ndef model(C, G, p):\n    v0, A, K_act, K_des, B_g, K_g = p\n    cs = np.maximum(C, 1e-9)\n    act = cs**2 / (cs**2 + K_act**2)\n    occ = act / (1.0 + cs / K_des)\n    g_sat = G / (G + K_g)\n    return np.maximum(v0 + A * occ + B_g * g_sat * occ, 7.51)\n```',
    24: 'The data shows a non-monotonic response to concentration (peaking around 50 nM, dropping at high C) and a saturating, multiplicative boost from the gradient that vanishes when no attractant is present. I model speed as a basal term plus an activation curve (Bell-shaped in log-C) multiplied by a gradient saturation factor, ensuring zero gradient effect at C=0.\n\n```python\nimport numpy as np\n\nN_PARAMS = 6\nPARAM_INIT = [12.0, 8.0, 4.0, 3.0, 10.0, 1.0]\n\ndef model(C, G, p):\n    v0, dv, mu_c, sig_c, dg, K_g = p\n    c_safe = np.maximum(C, 1e-9)\n    lc = np.log(c_safe)\n    bell = np.exp(-0.5 * ((lc - mu_c) / sig_c) ** 2)\n    g_sat = np.abs(G) / (np.abs(G) + K_g)\n    return np.maximum(v0 + dv * bell * (1.0 + dg * g_sat), 7.5)\n```',
    25: "Key insight: the gradient response is a *fractional* contribution (a fraction of the cell's current speed), not an additive constant, and high cAMP causes mild inhibition; this lets one saturating term scale with C.\n\n```python\nimport numpy as np\n\nN_PARAMS = 5\nPARAM_INIT = [12.0, 8.0, 10.0, 0.3, 100.0]\n\ndef model(C, G, p):\n    v0, A, K, f, Kg = p[0], p[1], p[2], p[3], p[4]\n    Cs = np.maximum(C, 1e-9)\n    h = (Cs / K) ** 2 / (1.0 + (Cs / K) ** 2)\n    base = v0 + A * h - 0.5 * np.log1p(Cs / K)\n    return np.maximum(base * (1.0 + f * G / (G + Kg)), 7.6)\n```",
    26: 'Speed is the sum of a basal velocity, a concentration-dependent term that peaks at intermediate C (Hill activation minus Hill inhibition), and a gradient-driven component that saturates in G and is gated by the local concentration via a simple saturation factor.\n\n```python\nimport numpy as np\n\nN_PARAMS = 7\nPARAM_INIT = [12.0, 8.0, 50.0, 4.0, 500.0, 3.0, 200.0]\n\ndef model(C, G, p):\n    v0, va, Ka, vi, Ki, gmax, Kg = p\n    C = np.maximum(C, 0.0)\n    G = np.maximum(G, 0.0)\n    act = va * C**2 / (Ka**2 + C**2)\n    inh = vi * C**2 / (Ki**2 + C**2)\n    gate = C / (C + Ka)\n    grad = gmax * G / (Kg + G) * gate\n    return np.maximum(v0 + act - inh + grad, 7.5)\n```',
    27: 'Idea: The data shows a non-monotonic speed response to concentration (peaking at intermediate C) and a gradient contribution that is strongly suppressed at high concentrations. I model this as a basal speed plus an activation term (Hill function on log-C) multiplied by a desensitization factor (inverse Hill on log-C), with the gradient term also gated by this same desensitization factor to reflect reduced chemotactic sensitivity at high background levels.\n\n```python\nimport numpy as np\n\nN_PARAMS = 6\nPARAM_INIT = [12.0, 5.0, 3.0, 3.0, 4.0, 2.0]\n\ndef model(C, G, p):\n    v0, A, K_act, K_inh, g_max, K_g = p\n    x = np.log1p(np.maximum(C, 0.0))\n    \n    # Activation: rises with log-concentration\n    act = x**2 / (x**2 + max(K_act, 1e-6)**2)\n    \n    # Desensitization: decreases with log-concentration\n    inh = max(K_inh, 1e-6)**2 / (max(K_inh, 1e-6)**2 + x**2)\n    \n    # Gradient: saturating, gated by desensitization\n    grad = g_max * np.abs(G) / (np.abs(G) + max(K_g, 1e-6)) * inh\n    \n    return np.maximum(v0 + A * act * inh + grad, 7.5)\n```',
    28: 'The data shows a clear biphasic concentration response (activation at low C, inhibition at high C) with a weak gradient effect that appears to scale with the activation level. I model this as a base speed plus an activated component (Michaelis-Menten activation × Hill inhibition) multiplied by a saturating gradient factor.\n\n```python\nN_PARAMS = 6\nPARAM_INIT = [12.0, 8.0, 50.0, 1e4, 2.0, 0.3]\n\ndef model(C, G, p):\n    c = np.maximum(C, 1e-9)\n    g = np.abs(G)\n    \n    # Activation: rises with C (Michaelis-Menten)\n    K_act = np.maximum(p[2], 1e-6)\n    act = c / (c + K_act)\n    \n    # Inhibition: falls at high C (Hill function)\n    K_inh = np.maximum(p[3], 1e-6)\n    n = np.maximum(p[4], 0.1)\n    inh = 1.0 - c**n / (c**n + K_inh**n)\n    \n    # Gradient enhancement: saturating, scales with activation\n    K_grad = np.maximum(1.0, 1e-6)\n    grad_factor = 1.0 + p[5] * g / (g + K_grad)\n    \n    # Combine: Base + Amplitude * Activated * Inhibited * Gradient\n    speed = p[0] + p[1] * act * inh * grad_factor\n    \n    return np.maximum(speed, 7.5)\n```',
    29: 'The data show a non-monotonic response to concentration (speed rises then falls) and a gradient effect that appears to depend on the local concentration level. I model speed as a baseline plus a saturating activation term minus a saturating inhibition term, with the gradient contribution scaled by a factor that decreases at high concentrations to reflect desensitization or noise saturation.\n\n```python\nimport numpy as np\n\nN_PARAMS = 6\nPARAM_INIT = [12.0, 5.0, 10.0, -4.0, 1000.0, 2.0]\n\ndef model(C, G, p):\n    v0, amp_act, K_act, amp_inh, K_inh, amp_g = p\n    c_safe = np.maximum(C, 1e-9)\n    \n    # Saturating activation and inhibition for concentration dependence\n    act = amp_act * (c_safe / (K_act + c_safe))\n    inh = amp_inh * (c_safe / (K_inh + c_safe))\n    \n    # Gradient response scaled by inverse of total signal strength (desensitization)\n    # As C increases, the relative impact of G decreases\n    sens = 1.0 / (1.0 + c_safe / K_act)\n    grad = amp_g * (G / (10.0 + G)) * sens\n    \n    speed = v0 + act + inh + grad\n    return np.maximum(speed, 7.5)\n```',
}
````
