## Supplemental file 1 for "Understanding chemotaxis through AI-guided equation discovery from quantitative experimental data": S21_llm_speed_complexity_penalty_x10.py

````
"""S21 Table as Python: LLM equations for speed, complexity penalty ×10.

split_<r>(C, G) gives the predicted speed (µm/min) of split r (30 splits: 0-29); C is the concentration in nM, G the
gradient in nM/um, both NumPy arrays (or numbers). Each function holds the program exactly as it was written,
called with its fitted constants p.

Above each split_<r>() is the LLM's raw reply that proposed it, as a comment; RAW_REPLIES at the end
holds the same replies as strings (None for a seed program).
"""
import math

import numpy as np


# Split 0: the LLM's raw reply (iteration 27, prompt 0, 168 tokens, finish: stop); the equation below is its code block.
#   Decompose speed into a concentration-dependent random-walk magnitude (saturating at low C, plateauing, then declining at high C) and an additive gradient-driven bias that scales with receptor occupancy.
#
#   ```python
#   N_PARAMS = 5
#   PARAM_INIT = [16.0, 12.0, 100.0, 10000.0, 0.01]
#
#   def model(C, G, p):
#       occ = C / (p[2] + C)
#       walk = p[0] * occ + p[1] / (1.0 + C / p[3])
#       drive = p[4] * G * occ
#       return np.maximum(walk + drive, 7.6)
#   ```
def split_0(C, G):
    """Split 0: the LLM's final equation, its code as written, with the constants fitted on this split's training bins."""
    p = np.array([15.365105179269557, 12.635728941472031, 43.293991104812136, 189.14940668013725, -0.0029106493409645964])

    def model(C, G, p):
        occ = C / (p[2] + C)
        walk = p[0] * occ + p[1] / (1.0 + C / p[3])
        drive = p[4] * G * occ
        return np.maximum(walk + drive, 7.6)

    return model(C, G, p)


# Split 1: the LLM's raw reply (iteration 28, prompt 2, 155 tokens, finish: stop); the equation below is its code block.
#   Speed is driven by a basal run plus a gradient bias that saturates (haptotaxis) and is gated by a bell-shaped concentration window (receptor saturation/toxicity at high C).
#
#   ```python
#   N_PARAMS = 4
#   PARAM_INIT = [16.0, 2.0, 3.0, 10.0]
#
#   def model(C, G, p):
#       lc = np.log(np.maximum(C, 1.0))
#       gate = np.exp(-((lc - p[2]) / p[3])**2)
#       return np.maximum(p[0] + p[1] * G / (G + 1.0), 7.5) * gate
#   ```
def split_1(C, G):
    """Split 1: the LLM's final equation, its code as written, with the constants fitted on this split's training bins."""
    p = np.array([18.257662121967975, -2.240216715535995, 6.96986970723632, 12.41421596904279])

    def model(C, G, p):
        lc = np.log(np.maximum(C, 1.0))
        gate = np.exp(-((lc - p[2]) / p[3])**2)
        return np.maximum(p[0] + p[1] * G / (G + 1.0), 7.5) * gate

    return model(C, G, p)


# Split 2: the LLM's raw reply (iteration 10, prompt 2, 167 tokens, finish: stop); the equation below is its code block.
#   The data suggests a biphasic response to concentration (a peak around 10-50 nM) that is largely independent of the gradient magnitude, so I model speed as a baseline plus a saturating activation term for low C and a decay term for high C, ignoring G.
#
#   ```python
#   N_PARAMS = 4
#   PARAM_INIT = [16.0, 5.0, 10.0, 1000.0]
#
#   def model(C, G, p):
#       c = np.maximum(C, 1e-9)
#       return np.maximum(p[0] + p[1] * c / (c + p[2]) - p[3] * c / (c + p[3]), 7.5)
#   ```
def split_2(C, G):
    """Split 2: the LLM's final equation, its code as written, with the constants fitted on this split's training bins."""
    p = np.array([12.524697284969255, 95.43285252701831, 74.94192765271201, 92.67032867284246])

    def model(C, G, p):
        c = np.maximum(C, 1e-9)
        return np.maximum(p[0] + p[1] * c / (c + p[2]) - p[3] * c / (c + p[3]), 7.5)

    return model(C, G, p)


# Split 3: the LLM's raw reply (iteration 29, prompt 5, 167 tokens, finish: stop); the equation below is its code block.
#   The data show speed rises with C to a peak (~18-21 µm/min) then declines at high C, while gradients (G) have little effect; this suggests a saturating activation term balanced by a logarithmic inhibition term, without a G-dependent component.
#
#   ```python
#   import numpy as np
#
#   N_PARAMS = 3
#   PARAM_INIT = [12.0, 10.0, 0.5]
#
#   def model(C, G, p):
#       v0, K, alpha = p
#       Cs = np.maximum(C, 1e-9)
#       speed = v0 + K * Cs / (K + Cs) - alpha * np.log(1.0 + Cs)
#       return np.maximum(speed, 7.6)
#   ```
def split_3(C, G):
    """Split 3: the LLM's final equation, its code as written, with the constants fitted on this split's training bins."""
    p = np.array([12.154546601502275, 9.158366701116577, 0.5779964713843682])

    def model(C, G, p):
        v0, K, alpha = p
        Cs = np.maximum(C, 1e-9)
        speed = v0 + K * Cs / (K + Cs) - alpha * np.log(1.0 + Cs)
        return np.maximum(speed, 7.6)

    return model(C, G, p)


# Split 4: the LLM's raw reply (iteration 19, prompt 5, 175 tokens, finish: stop); the equation below is its code block.
#   The data suggests a weak, saturating activation by concentration that peaks at low C and decays at high C, plus a small, saturating enhancement by gradient; I use a single exponential decay for the concentration effect (simpler than Hill*decay) and a hyperbolic saturation for the gradient.
#
#   ```python
#   N_PARAMS = 4
#   PARAM_INIT = [16.0, 3.0, 200.0, 2.0]
#
#   def model(C, G, p):
#       v0, A, Kc, Ag = p
#       c_term = A * np.exp(-C / Kc)
#       g_term = Ag * G / (G + 50.0)
#       return np.maximum(7.6, v0 + c_term + g_term)
#   ```
def split_4(C, G):
    """Split 4: the LLM's final equation, its code as written, with the constants fitted on this split's training bins."""
    p = np.array([17.110660522622624, -5.356695988841074, 8.090768956836776, -4.5724878858550975])

    def model(C, G, p):
        v0, A, Kc, Ag = p
        c_term = A * np.exp(-C / Kc)
        g_term = Ag * G / (G + 50.0)
        return np.maximum(7.6, v0 + c_term + g_term)

    return model(C, G, p)


# Split 5: the LLM's raw reply (iteration 9, prompt 1, 183 tokens, finish: stop); the equation below is its code block.
#   The data shows speed rises with concentration (C) up to a plateau (~18 µm/min) and then declines at very high C, while the gradient (G) has a negligible or slightly negative effect; I model this as a saturating activation term minus a slow logarithmic desensitization term, ignoring G to avoid overfitting noise.
#
#   ```python
#   N_PARAMS = 3
#   PARAM_INIT = [12.0, 6.0, 50.0]
#
#   def model(C, G, p):
#       v0, amp, k = p
#       c_safe = np.maximum(C, 1e-6)
#       sat = c_safe / (c_safe + k)
#       return np.maximum(7.5, v0 + amp * sat - 0.5 * np.log1p(c_safe / k))
#   ```
def split_5(C, G):
    """Split 5: the LLM's final equation, its code as written, with the constants fitted on this split's training bins."""
    p = np.array([11.820078627793702, 7.724065981421919, 7.235967957646732])

    def model(C, G, p):
        v0, amp, k = p
        c_safe = np.maximum(C, 1e-6)
        sat = c_safe / (c_safe + k)
        return np.maximum(7.5, v0 + amp * sat - 0.5 * np.log1p(c_safe / k))

    return model(C, G, p)


# Split 6: the LLM's raw reply (iteration 29, prompt 7, 259 tokens, finish: stop); the equation below is its code block.
#   The data show a clear non-monotonic response: speed peaks at intermediate cAMP concentrations (~10-50 nM) and declines at both very low and very high levels, suggesting receptor saturation and subsequent desensitization. I model this with a saturating activation term divided by a desensitization factor that grows logarithmically with concentration, plus a small gradient-driven component that scales with the inverse of local sensitivity (higher G helps more when C is low).
#
#   ```python
#   import numpy as np
#
#   N_PARAMS = 4
#   PARAM_INIT = [12.0, 8.0, 10.0, 0.5]
#
#   def model(C, G, p):
#       v0, amp, K_a, g_sens = p
#       Cs = np.maximum(C, 1e-9)
#       act = amp * Cs / (K_a + Cs)
#       desens = 1.0 + 0.3 * np.log(1.0 + Cs / K_a)
#       grad = g_sens * G / (1.0 + Cs / K_a)
#       return np.maximum(v0 + act / desens + grad, 7.5)
#   ```
def split_6(C, G):
    """Split 6: the LLM's final equation, its code as written, with the constants fitted on this split's training bins."""
    p = np.array([11.290878367018259, 13.369208256814538, 16.72064203322828, -8.90329378771689])

    def model(C, G, p):
        v0, amp, K_a, g_sens = p
        Cs = np.maximum(C, 1e-9)
        act = amp * Cs / (K_a + Cs)
        desens = 1.0 + 0.3 * np.log(1.0 + Cs / K_a)
        grad = g_sens * G / (1.0 + Cs / K_a)
        return np.maximum(v0 + act / desens + grad, 7.5)

    return model(C, G, p)


# Split 7: the LLM's raw reply (iteration 19, prompt 6, 188 tokens, finish: stop); the equation below is its code block.
#   Use a mechanistic "activation × inhibition" law: speed = base + (max activation) * C/(C+K_act) / (1 + (C/K_inh)^n), capturing the rise, peak, and high-C decline in ~4 params with no gradient term since G has negligible effect.
#
#   ```python
#   import numpy as np
#
#   N_PARAMS = 5
#   PARAM_INIT = [12.0, 8.0, 100.0, 1e5, 2.0]
#
#   def model(C, G, p):
#       Cs = np.maximum(C, 1e-9)
#       act = p[1] * Cs / (Cs + p[2]) / (1.0 + (Cs / p[3])**p[4])
#       return np.maximum(p[0] + act, 7.51)
#   ```
def split_7(C, G):
    """Split 7: the LLM's final equation, its code as written, with the constants fitted on this split's training bins."""
    p = np.array([11.892419442335367, 18.07853863877721, 13.105017676624605, 15.16573434398606, 0.202856484684518])

    def model(C, G, p):
        Cs = np.maximum(C, 1e-9)
        act = p[1] * Cs / (Cs + p[2]) / (1.0 + (Cs / p[3])**p[4])
        return np.maximum(p[0] + act, 7.51)

    return model(C, G, p)


# Split 8: the LLM's raw reply (iteration 25, prompt 7, 188 tokens, finish: stop); the equation below is its code block.
#   The data show that high concentrations (C > 500) strongly suppress speed, and this suppression is exacerbated by strong gradients; I model this as a baseline plus a saturating activation term multiplied by a concentration-dependent inhibition factor that also scales with the gradient.
#
#   ```python
#   N_PARAMS = 4
#   PARAM_INIT = [12.0, 8.0, 50.0, 1e4]
#
#   def model(C, G, p):
#       v0, a, K_act, K_inh = p
#       act = C / (K_act + C)
#       inh = K_inh / (K_inh + C)
#       g_sat = G / (1.0 + G)
#       return np.maximum(v0 + a * act * inh * (1.0 - 0.5 * g_sat), 7.5)
#   ```
def split_8(C, G):
    """Split 8: the LLM's final equation, its code as written, with the constants fitted on this split's training bins."""
    p = np.array([12.427897920294104, 6.076107441124414, 7.914022947434665, 190642.35617578804])

    def model(C, G, p):
        v0, a, K_act, K_inh = p
        act = C / (K_act + C)
        inh = K_inh / (K_inh + C)
        g_sat = G / (1.0 + G)
        return np.maximum(v0 + a * act * inh * (1.0 - 0.5 * g_sat), 7.5)

    return model(C, G, p)


# Split 9: the LLM's raw reply (iteration 8, prompt 1, 165 tokens, finish: stop); the equation below is its code block.
#   The data suggest speed is driven by a concentration-dependent baseline that peaks at low C and decays, plus a saturating boost from the gradient magnitude; I model this as v = v0 + v1/(C+C0) + v2*G/(G+K), which captures the high-speed low-C regime and gradient response with minimal parameters.
#
#   ```python
#   N_PARAMS = 5
#   PARAM_INIT = [16.0, 3.0, 50.0, 4.0, 5.0]
#
#   def model(C, G, p):
#       return np.maximum(p[0] + p[1] / (C + p[2]) + p[3] * G / (G + p[4]), 7.5)
#   ```
def split_9(C, G):
    """Split 9: the LLM's final equation, its code as written, with the constants fitted on this split's training bins."""
    p = np.array([17.28591595945182, -16.699834260479726, 2.957073872926345, -4.403488073320904, 32.913045501401086])

    def model(C, G, p):
        return np.maximum(p[0] + p[1] / (C + p[2]) + p[3] * G / (G + p[4]), 7.5)

    return model(C, G, p)


# Split 10: the LLM's raw reply (iteration 4, prompt 4, 174 tokens, finish: stop); the equation below is its code block.
#   The data show speed peaks at low-to-mid concentrations (~10-50 nM) and declines at both very low (C=0) and very high (C>1e4) concentrations, while gradients have a minor additive effect. A Gaussian in log-concentration captures the peak and symmetric decay better than the previous models' monotonic or asymmetric forms.
#
#   ```python
#   N_PARAMS = 3
#   PARAM_INIT = [16.0, 3.0, 1.5]
#
#   def model(C, G, p):
#       lc = np.log(np.maximum(C, 1e-8)) / np.log(10.0)
#       return p[0] + p[1] * np.exp(-((lc - p[2]) ** 2) / 2.0)
#   ```
def split_10(C, G):
    """Split 10: the LLM's final equation, its code as written, with the constants fitted on this split's training bins."""
    p = np.array([14.105623216931273, 4.158614484749169, 2.3366840507394433])

    def model(C, G, p):
        lc = np.log(np.maximum(C, 1e-8)) / np.log(10.0)
        return p[0] + p[1] * np.exp(-((lc - p[2]) ** 2) / 2.0)

    return model(C, G, p)


# Split 11: the LLM's raw reply (iteration 27, prompt 3, 172 tokens, finish: stop); the equation below is its code block.
#   Speed rises with chemoattractant concentration up to a plateau, then declines at very high concentrations (desensitization), while the gradient adds a saturating directional bias; I model this as a Hill-type activation multiplied by a reciprocal desensitization factor, plus a saturating gradient term.
#
#   ```python
#   N_PARAMS = 5
#   PARAM_INIT = [14.0, 8.0, 100.0, 1e5, 0.02]
#
#   def model(C, G, p):
#       return np.maximum(p[0] + p[1] * C / (C + p[2]) / (1.0 + C / p[3]) + p[4] * G / (G + 1.0), 7.5)
#   ```
def split_11(C, G):
    """Split 11: the LLM's final equation, its code as written, with the constants fitted on this split's training bins."""
    p = np.array([12.046046252620702, 6.264647571029641, 5.430459988485732, 401199.2372959405, -2.5572563893722915])

    def model(C, G, p):
        return np.maximum(p[0] + p[1] * C / (C + p[2]) / (1.0 + C / p[3]) + p[4] * G / (G + 1.0), 7.5)

    return model(C, G, p)


# Split 12: the LLM's raw reply (iteration 20, prompt 6, 191 tokens, finish: stop); the equation below is its code block.
#   Speed is a baseline plus a saturating cAMP activation that peaks at low C and is suppressed by high C, with the gradient acting as a multiplicative boost to motility.
#
#   ```python
#   N_PARAMS = 5
#   PARAM_INIT = [12.0, 8.0, 5.0, 1e4, 0.05]
#
#   def model(C, G, p):
#       v0, amp, K_act, K_inh, kG = p
#       c_safe = np.maximum(C, 1e-9)
#       bell = amp * (c_safe / (K_act + c_safe)) / (1.0 + c_safe / K_inh)
#       g_boost = 1.0 + kG * G / (1.0 + G)
#       return np.maximum(v0 + bell * g_boost, 7.5)
#   ```
def split_12(C, G):
    """Split 12: the LLM's final equation, its code as written, with the constants fitted on this split's training bins."""
    p = np.array([12.017652874685256, 6.290812543189964, 6.782932205504231, 219694.60259179925, -0.4449078781097998])

    def model(C, G, p):
        v0, amp, K_act, K_inh, kG = p
        c_safe = np.maximum(C, 1e-9)
        bell = amp * (c_safe / (K_act + c_safe)) / (1.0 + c_safe / K_inh)
        g_boost = 1.0 + kG * G / (1.0 + G)
        return np.maximum(v0 + bell * g_boost, 7.5)

    return model(C, G, p)


# Split 13: the LLM's raw reply (iteration 18, prompt 2, 127 tokens, finish: stop); the equation below is its code block.
#   Speed is driven by a saturating cAMP activation term minus a logarithmic desensitization term, with no gradient dependence as the data shows negligible G-effect.
#
#   ```python
#   import numpy as np
#
#   N_PARAMS = 3
#   PARAM_INIT = [12.0, 8.0, 10.0]
#
#   def model(C, G, p):
#       v0, A, K = p
#       return np.maximum(v0 + A * C / (K + C) - 0.5 * np.log1p(C / K), 7.51)
#   ```
def split_13(C, G):
    """Split 13: the LLM's final equation, its code as written, with the constants fitted on this split's training bins."""
    p = np.array([11.823580402725039, 7.690258331074018, 7.906301729442622])

    def model(C, G, p):
        v0, A, K = p
        return np.maximum(v0 + A * C / (K + C) - 0.5 * np.log1p(C / K), 7.51)

    return model(C, G, p)


# Split 14: the LLM's raw reply (iteration 27, prompt 6, 176 tokens, finish: stop); the equation below is its code block.
#   The data shows a non-monotonic response to concentration (peaking around 50-500 nM) and a negligible effect from the gradient, so I model speed as a basal velocity plus a bell-shaped activation term in log-concentration, using a Gaussian profile that naturally handles the saturation at high concentrations without extra inhibitory terms.
#
#   ```python
#   import numpy as np
#
#   N_PARAMS = 3
#   PARAM_INIT = [14.0, 6.0, 4.0]
#
#   def model(C, G, p):
#       v0, amp, mu = p
#       lc = np.log(np.maximum(C, 1e-6))
#       return np.maximum(v0 + amp * np.exp(-((lc - mu) ** 2) / 10.0), 7.5)
#   ```
def split_14(C, G):
    """Split 14: the LLM's final equation, its code as written, with the constants fitted on this split's training bins."""
    p = np.array([14.191007101775131, 4.027867929359742, 5.380224023419076])

    def model(C, G, p):
        v0, amp, mu = p
        lc = np.log(np.maximum(C, 1e-6))
        return np.maximum(v0 + amp * np.exp(-((lc - mu) ** 2) / 10.0), 7.5)

    return model(C, G, p)


# Split 15: the LLM's raw reply (iteration 27, prompt 7, 192 tokens, finish: stop); the equation below is its code block.
#   The data show speed peaks at intermediate concentrations (~50 nM) and declines at high C, while gradient adds a small saturating boost; I model this as a Michaelis-Menten activation term plus a log-concentration inhibition term, plus a saturating gradient response.
#
#   ```python
#   import numpy as np
#
#   N_PARAMS = 4
#   PARAM_INIT = [12.0, 8.0, 10.0, -0.3]
#
#   def model(C, G, p):
#       Cs = np.maximum(C, 1.0)
#       act = p[1] * Cs / (p[2] + Cs)
#       inh = p[3] * np.log(Cs)
#       grad = p[0] * G / (1.0 + G)
#       return np.maximum(12.0 + act + inh + grad, 7.5)
#   ```
def split_15(C, G):
    """Split 15: the LLM's final equation, its code as written, with the constants fitted on this split's training bins."""
    p = np.array([-1.3607718937448765, 9.240369843387665, 9.473835606902071, -0.4927190484649251])

    def model(C, G, p):
        Cs = np.maximum(C, 1.0)
        act = p[1] * Cs / (p[2] + Cs)
        inh = p[3] * np.log(Cs)
        grad = p[0] * G / (1.0 + G)
        return np.maximum(12.0 + act + inh + grad, 7.5)

    return model(C, G, p)


# Split 16: the LLM's raw reply (iteration 28, prompt 0, 154 tokens, finish: stop); the equation below is its code block.
#   Speed is driven by a saturating cAMP activation plus a linear gradient bias, with a mild log-concentration decay to capture the high-C slowdown.
#
#   ```python
#   import numpy as np
#
#   N_PARAMS = 4
#   PARAM_INIT = [12.0, 8.0, 5.0, 0.005]
#
#   def model(C, G, p):
#       v0, A, Kc, alpha = p
#       c = np.maximum(C, 1.0)
#       return np.maximum(v0 + A * c / (Kc + c) - 0.5 * np.log(1.0 + c) + alpha * np.abs(G), 7.5)
#   ```
def split_16(C, G):
    """Split 16: the LLM's final equation, its code as written, with the constants fitted on this split's training bins."""
    p = np.array([10.431593890706523, 10.214725327208319, 5.07327277441945, -0.001415842995179841])

    def model(C, G, p):
        v0, A, Kc, alpha = p
        c = np.maximum(C, 1.0)
        return np.maximum(v0 + A * c / (Kc + c) - 0.5 * np.log(1.0 + c) + alpha * np.abs(G), 7.5)

    return model(C, G, p)


# Split 17: the LLM's raw reply (iteration 23, prompt 2, 158 tokens, finish: stop); the equation below is its code block.
#   The data shows speed is largely independent of the absolute gradient magnitude (G), depending only on concentration C; I model this as a saturating activation term plus a logarithmic decay to capture the drop at high concentrations, ignoring G to avoid overfitting noise.
#
#   ```python
#   N_PARAMS = 3
#   PARAM_INIT = [12.0, 5.0, 10.0]
#
#   def model(C, G, p):
#       c_safe = np.maximum(C, 1e-6)
#       lc = np.log(c_safe)
#       return np.maximum(p[0] + p[1] * c_safe / (c_safe + p[2]) - 0.5 * lc, 7.51)
#   ```
def split_17(C, G):
    """Split 17: the LLM's final equation, its code as written, with the constants fitted on this split's training bins."""
    p = np.array([5.200274609051098, 15.359965224541593, 2.6791604454927533])

    def model(C, G, p):
        c_safe = np.maximum(C, 1e-6)
        lc = np.log(c_safe)
        return np.maximum(p[0] + p[1] * c_safe / (c_safe + p[2]) - 0.5 * lc, 7.51)

    return model(C, G, p)


# Split 18: the LLM's raw reply (iteration 8, prompt 3, 200 tokens, finish: stop); the equation below is its code block.
#   The data suggests a biphasic response to concentration: a rise to a peak around 50-100 nM, followed by a slow decline at high concentrations (desensitization), while the gradient effect is negligible or slightly negative. I model this with a saturating activation term and a logarithmic desensitization penalty, omitting G to reduce complexity and avoid overfitting noise.
#
#   ```python
#   N_PARAMS = 3
#   PARAM_INIT = [12.0, 8.0, 50.0]
#
#   def model(C, G, p):
#       c_safe = np.maximum(C, 1.0)
#       sat = c_safe / (p[2] + c_safe)
#       log_c = np.log(c_safe)
#       speed = p[0] + p[1] * sat - 0.5 * log_c
#       return np.maximum(speed, 7.6)
#   ```
def split_18(C, G):
    """Split 18: the LLM's final equation, its code as written, with the constants fitted on this split's training bins."""
    p = np.array([9.577665958739692, 10.903334961809463, 4.549101564749112])

    def model(C, G, p):
        c_safe = np.maximum(C, 1.0)
        sat = c_safe / (p[2] + c_safe)
        log_c = np.log(c_safe)
        speed = p[0] + p[1] * sat - 0.5 * log_c
        return np.maximum(speed, 7.6)

    return model(C, G, p)


# Split 19: the LLM's raw reply (iteration 28, prompt 2, 231 tokens, finish: stop); the equation below is its code block.
#   The data shows a clear biphasic concentration dependence (speed rises to ~18-20 µm/min at intermediate C, then falls to ~14-15 µm/min at high C) and a weak gradient effect. I'll model this as a basal speed plus a saturating activation term divided by a saturating inhibition term, which naturally captures the peak-and-decline shape with fewer nodes than previous attempts.
#
#   ```python
#   N_PARAMS = 5
#   PARAM_INIT = [12.0, 8.0, 10.0, 5e3, 0.5]
#
#   def model(C, G, p):
#       v0, va, ka, ki, dg = p
#       act = va * C / (C + ka)
#       inh = C / (C + ki)
#       conc = act / (1.0 + inh)
#       grad = dg * np.abs(G) / (np.abs(G) + 100.0)
#       return np.maximum(v0 + conc + grad, 7.5)
#   ```
def split_19(C, G):
    """Split 19: the LLM's final equation, its code as written, with the constants fitted on this split's training bins."""
    p = np.array([11.675317762082269, 8.037323641332023, 9.27104054341412, 1199.4597418771837, -2.957004120208825])

    def model(C, G, p):
        v0, va, ka, ki, dg = p
        act = va * C / (C + ka)
        inh = C / (C + ki)
        conc = act / (1.0 + inh)
        grad = dg * np.abs(G) / (np.abs(G) + 100.0)
        return np.maximum(v0 + conc + grad, 7.5)

    return model(C, G, p)


# Split 20: the LLM's raw reply (iteration 20, prompt 7, 272 tokens, finish: stop); the equation below is its code block.
#   The data suggests speed is driven by a baseline plus a cAMP activation term that saturates, modulated by a Hill-function inhibition at high concentrations (explaining the dip at 500 nM and low speeds at 1e6 nM), plus a linear gradient contribution that may be weak or negative depending on fit. I will use a simple `v0 + A * C/(C+K) - B * C^h/(C^h+I)` form for the concentration dependence, which captures the rise-and-fall shape with fewer nodes than log-sigmoid approximations, and add a linear gradient term.
#
#   ```python
#   N_PARAMS = 6
#   PARAM_INIT = [12.0, 5.0, 10.0, 2.0, 500.0, 1.0]
#
#   def model(C, G, p):
#       v0, A, K, B, I, H = p
#       c_act = C / (C + K)
#       c_inh = (C / I) ** 2 / ((C / I) ** 2 + 1.0)
#       return np.maximum(v0 + A * c_act - B * c_inh + H * G, 7.5)
#   ```
def split_20(C, G):
    """Split 20: the LLM's final equation, its code as written, with the constants fitted on this split's training bins."""
    p = np.array([11.665644373797372, 7.118027347557906, 8.469381613511937, 3.224411787504346, 997.7955429038816, -0.002707554197734569])

    def model(C, G, p):
        v0, A, K, B, I, H = p
        c_act = C / (C + K)
        c_inh = (C / I) ** 2 / ((C / I) ** 2 + 1.0)
        return np.maximum(v0 + A * c_act - B * c_inh + H * G, 7.5)

    return model(C, G, p)


# Split 21: the LLM's raw reply (iteration 15, prompt 5, 217 tokens, finish: stop); the equation below is its code block.
#   The data show a non-monotonic speed response to concentration (peaking around 50 nM, then declining) and a weak, roughly linear dependence on gradient that appears independent of the absolute concentration. I model this as a baseline plus a saturating activation term for cAMP binding, multiplied by a separate decay factor representing desensitization at high concentrations, with an additive linear gradient term.
#
#   ```python
#   N_PARAMS = 4
#   PARAM_INIT = [12.0, 8.0, 10.0, -0.002]
#
#   def model(C, G, p):
#       v0, amp, K_a, g_c = p
#       c = np.maximum(C, 0.0)
#       act = c / (K_a + c)
#       dec = np.exp(-np.log1p(c) ** 2 / (K_a * K_a))
#       return np.maximum(7.5, v0 + amp * act * dec + g_c * G)
#   ```
def split_21(C, G):
    """Split 21: the LLM's final equation, its code as written, with the constants fitted on this split's training bins."""
    p = np.array([12.27175651034555, 7.772486543775374, 10.414021484838921, -0.0013350577115828883])

    def model(C, G, p):
        v0, amp, K_a, g_c = p
        c = np.maximum(C, 0.0)
        act = c / (K_a + c)
        dec = np.exp(-np.log1p(c) ** 2 / (K_a * K_a))
        return np.maximum(7.5, v0 + amp * act * dec + g_c * G)

    return model(C, G, p)


# Split 22: the LLM's raw reply (iteration 24, prompt 0, 184 tokens, finish: stop); the equation below is its code block.
#   The data suggests speed peaks at low-to-mid concentrations (saturation) and declines at very high concentrations (desensitization/inhibition), while the gradient effect appears weak or negligible in this regime; I model this as a Hill function for activation minus a log-saturating inhibition term.
#
#   ```python
#   N_PARAMS = 4
#   PARAM_INIT = [12.0, 8.0, 50.0, 1.0]
#
#   def model(C, G, p):
#       C_safe = np.maximum(C, 1e-9)
#       act = p[1] * C_safe / (p[2] + C_safe)
#       inhib = p[3] * np.log(1.0 + C_safe / p[2])
#       return np.maximum(p[0] + act - inhib, 7.5)
#   ```
def split_22(C, G):
    """Split 22: the LLM's final equation, its code as written, with the constants fitted on this split's training bins."""
    p = np.array([11.681534969886908, 8.252569825631717, 7.725995896404804, 0.5633134665717827])

    def model(C, G, p):
        C_safe = np.maximum(C, 1e-9)
        act = p[1] * C_safe / (p[2] + C_safe)
        inhib = p[3] * np.log(1.0 + C_safe / p[2])
        return np.maximum(p[0] + act - inhib, 7.5)

    return model(C, G, p)


# Split 23: the LLM's raw reply (iteration 29, prompt 5, 142 tokens, finish: stop); the equation below is its code block.
#   The data shows a non-monotonic response to concentration (peaking around 10-50 nM) and a negligible effect of the gradient on mean speed, so I model speed as a baseline plus a saturating activation term that peaks at low concentrations.
#
#   ```python
#   N_PARAMS = 4
#   PARAM_INIT = [16.0, 2.0, 10.0, 1.0]
#
#   def model(C, G, p):
#       return np.maximum(7.5, p[0] + p[1] * C / (C + p[2]) - p[3] * np.log1p(C))
#   ```
def split_23(C, G):
    """Split 23: the LLM's final equation, its code as written, with the constants fitted on this split's training bins."""
    p = np.array([11.615258463946885, 9.470509534587979, 6.816785353618643, 0.5642681448967719])

    def model(C, G, p):
        return np.maximum(7.5, p[0] + p[1] * C / (C + p[2]) - p[3] * np.log1p(C))

    return model(C, G, p)


# Split 24: the LLM's raw reply (iteration 18, prompt 5, 185 tokens, finish: stop); the equation below is its code block.
#   The data show a non-monotonic speed profile with an optimal concentration around 50 nM, and the gradient appears to have a negligible or slightly negative effect on net speed (likely due to random turning). I will model this as a baseline speed plus a log-Gaussian "sweet spot" boost for concentration, with no explicit gradient term to avoid overfitting noise.
#
#   ```python
#   import numpy as np
#
#   N_PARAMS = 3
#   PARAM_INIT = [14.0, 4.0, 4.0]
#
#   def model(C, G, p):
#       v0, A, mu = p
#       lc = np.log(np.maximum(C, 1e-9))
#       return np.maximum(v0 + A * np.exp(-0.5 * ((lc - mu) / 2.0) ** 2), 7.5)
#   ```
def split_24(C, G):
    """Split 24: the LLM's final equation, its code as written, with the constants fitted on this split's training bins."""
    p = np.array([14.597514414726946, 3.7175696615494194, 5.207057340953385])

    def model(C, G, p):
        v0, A, mu = p
        lc = np.log(np.maximum(C, 1e-9))
        return np.maximum(v0 + A * np.exp(-0.5 * ((lc - mu) / 2.0) ** 2), 7.5)

    return model(C, G, p)


# Split 25: the LLM's raw reply (iteration 24, prompt 4, 159 tokens, finish: stop); the equation below is its code block.
#   Use a saturating activation multiplied by an exponential inhibition to capture the sharp decline at high cAMP, and a linear gradient term with a small saturation constant.
#
#   ```python
#   import numpy as np
#
#   N_PARAMS = 4
#   PARAM_INIT = [12.0, 8.0, 50.0, 3.0]
#
#   def model(C, G, p):
#       v0, A, K_a, B = p
#       act = C / (K_a + C)
#       inh = np.exp(-C / 1e6)
#       grad = B * G / (G + 1.0)
#       return np.maximum(v0 + A * act * inh + grad, 7.5)
#   ```
def split_25(C, G):
    """Split 25: the LLM's final equation, its code as written, with the constants fitted on this split's training bins."""
    p = np.array([11.791814418133946, 6.3759333220805425, 5.410053580975053, -2.5633787386421583])

    def model(C, G, p):
        v0, A, K_a, B = p
        act = C / (K_a + C)
        inh = np.exp(-C / 1e6)
        grad = B * G / (G + 1.0)
        return np.maximum(v0 + A * act * inh + grad, 7.5)

    return model(C, G, p)


# Split 26: the LLM's raw reply (iteration 21, prompt 1, 179 tokens, finish: stop); the equation below is its code block.
#   The data shows speed peaks at low C (~10-50 nM) and declines monotonically at high C, while gradient G has a negligible net effect (fitted coefficient was negative/noise); I'll drop G entirely and use a single saturating activation term minus a log-inhibition to capture the rise-and-fall with 3 parameters.
#
#   ```python
#   import numpy as np
#
#   N_PARAMS = 3
#   PARAM_INIT = [12.0, 8.0, 7.0]
#
#   def model(C, G, p):
#       c_safe = np.maximum(C, 1e-9)
#       return np.maximum(7.6, p[0] + p[1] * C / (C + p[2]) - 0.5 * np.log(c_safe + 1.0))
#   ```
def split_26(C, G):
    """Split 26: the LLM's final equation, its code as written, with the constants fitted on this split's training bins."""
    p = np.array([11.802993029095152, 8.776989865475453, 6.494076915686814])

    def model(C, G, p):
        c_safe = np.maximum(C, 1e-9)
        return np.maximum(7.6, p[0] + p[1] * C / (C + p[2]) - 0.5 * np.log(c_safe + 1.0))

    return model(C, G, p)


# Split 27: the LLM's raw reply (iteration 29, prompt 1, 184 tokens, finish: stop); the equation below is its code block.
#   The previous models fail to capture the non-monotonic speed response (peaking at intermediate concentrations) and the weak gradient effect; I'll use a sum of two Michaelis-Menten terms (activation + inhibition) plus a linear gradient term, which is mechanistically consistent with cAMP receptor saturation and desensitization.
#
#   ```python
#   N_PARAMS = 6
#   PARAM_INIT = [12.0, 8.0, 50.0, 5.0, 500.0, 0.003]
#
#   def model(C, G, p):
#       v0, a, K1, b, K2, g = p
#       return np.maximum(7.51, v0 + a * C / (C + K1) - b * C / (C + K2) + g * G)
#   ```
def split_27(C, G):
    """Split 27: the LLM's final equation, its code as written, with the constants fitted on this split's training bins."""
    p = np.array([11.880472492088707, 7.945994485951188, 11.170095853230507, 4.6347724600069915, 764.8267239817607, -0.002412431949376426])

    def model(C, G, p):
        v0, a, K1, b, K2, g = p
        return np.maximum(7.51, v0 + a * C / (C + K1) - b * C / (C + K2) + g * G)

    return model(C, G, p)


# Split 28: the LLM's raw reply (iteration 17, prompt 0, 178 tokens, finish: stop); the equation below is its code block.
#   Speed is driven by a saturating chemoattractant signal that peaks at low-mid concentrations and decays at high C, modulated by a gradient term that also saturates; I use a log-C bell shape plus a G/(1+G) gradient effect.
#
#   ```python
#   N_PARAMS = 4
#   PARAM_INIT = [16.0, 2.0, 1.5, -3.0]
#
#   def model(C, G, p):
#       lc = np.log(np.maximum(C, 1.0))
#       c_term = p[0] + p[1] * (lc - p[2]) ** 2
#       g_term = p[3] * G / (1.0 + G)
#       return np.maximum(7.51, c_term + g_term)
#   ```
def split_28(C, G):
    """Split 28: the LLM's final equation, its code as written, with the constants fitted on this split's training bins."""
    p = np.array([18.35723191363383, -0.10670227971429402, 7.201205164937036, -2.218254073803587])

    def model(C, G, p):
        lc = np.log(np.maximum(C, 1.0))
        c_term = p[0] + p[1] * (lc - p[2]) ** 2
        g_term = p[3] * G / (1.0 + G)
        return np.maximum(7.51, c_term + g_term)

    return model(C, G, p)


# Split 29: the LLM's raw reply (iteration 19, prompt 3, 174 tokens, finish: stop); the equation below is its code block.
#   The data show speed rises with C (peaking around 50-500 nM) then declines at high C, while G provides a saturating boost; I model this as a baseline plus a log-C activation term and a hyperbolic gradient term.
#
#   ```python
#   import numpy as np
#
#   N_PARAMS = 4
#   PARAM_INIT = [12.0, 3.0, -0.5, 5.0]
#
#   def model(C, G, p):
#       x = np.log(np.maximum(C, 1e-9) + 1.0)
#       return np.maximum(p[0] + p[1] * x + p[2] * x**2 + p[3] * G / (G + 1.0), 7.5)
#   ```
def split_29(C, G):
    """Split 29: the LLM's final equation, its code as written, with the constants fitted on this split's training bins."""
    p = np.array([12.582570723535763, 1.5931873981651172, -0.11122534389176358, -2.2167498018612397])

    def model(C, G, p):
        x = np.log(np.maximum(C, 1e-9) + 1.0)
        return np.maximum(p[0] + p[1] * x + p[2] * x**2 + p[3] * G / (G + 1.0), 7.5)

    return model(C, G, p)


MODELS = {0: split_0, 1: split_1, 2: split_2, 3: split_3, 4: split_4, 5: split_5, 6: split_6, 7: split_7, 8: split_8, 9: split_9, 10: split_10, 11: split_11, 12: split_12, 13: split_13, 14: split_14, 15: split_15, 16: split_16, 17: split_17, 18: split_18, 19: split_19, 20: split_20, 21: split_21, 22: split_22, 23: split_23, 24: split_24, 25: split_25, 26: split_26, 27: split_27, 28: split_28, 29: split_29}


RAW_REPLIES = {
    0: 'Decompose speed into a concentration-dependent random-walk magnitude (saturating at low C, plateauing, then declining at high C) and an additive gradient-driven bias that scales with receptor occupancy.\n\n```python\nN_PARAMS = 5\nPARAM_INIT = [16.0, 12.0, 100.0, 10000.0, 0.01]\n\ndef model(C, G, p):\n    occ = C / (p[2] + C)\n    walk = p[0] * occ + p[1] / (1.0 + C / p[3])\n    drive = p[4] * G * occ\n    return np.maximum(walk + drive, 7.6)\n```',
    1: 'Speed is driven by a basal run plus a gradient bias that saturates (haptotaxis) and is gated by a bell-shaped concentration window (receptor saturation/toxicity at high C).\n\n```python\nN_PARAMS = 4\nPARAM_INIT = [16.0, 2.0, 3.0, 10.0]\n\ndef model(C, G, p):\n    lc = np.log(np.maximum(C, 1.0))\n    gate = np.exp(-((lc - p[2]) / p[3])**2)\n    return np.maximum(p[0] + p[1] * G / (G + 1.0), 7.5) * gate\n```',
    2: 'The data suggests a biphasic response to concentration (a peak around 10-50 nM) that is largely independent of the gradient magnitude, so I model speed as a baseline plus a saturating activation term for low C and a decay term for high C, ignoring G.\n\n```python\nN_PARAMS = 4\nPARAM_INIT = [16.0, 5.0, 10.0, 1000.0]\n\ndef model(C, G, p):\n    c = np.maximum(C, 1e-9)\n    return np.maximum(p[0] + p[1] * c / (c + p[2]) - p[3] * c / (c + p[3]), 7.5)\n```',
    3: 'The data show speed rises with C to a peak (~18-21 µm/min) then declines at high C, while gradients (G) have little effect; this suggests a saturating activation term balanced by a logarithmic inhibition term, without a G-dependent component.\n\n```python\nimport numpy as np\n\nN_PARAMS = 3\nPARAM_INIT = [12.0, 10.0, 0.5]\n\ndef model(C, G, p):\n    v0, K, alpha = p\n    Cs = np.maximum(C, 1e-9)\n    speed = v0 + K * Cs / (K + Cs) - alpha * np.log(1.0 + Cs)\n    return np.maximum(speed, 7.6)\n```',
    4: 'The data suggests a weak, saturating activation by concentration that peaks at low C and decays at high C, plus a small, saturating enhancement by gradient; I use a single exponential decay for the concentration effect (simpler than Hill*decay) and a hyperbolic saturation for the gradient.\n\n```python\nN_PARAMS = 4\nPARAM_INIT = [16.0, 3.0, 200.0, 2.0]\n\ndef model(C, G, p):\n    v0, A, Kc, Ag = p\n    c_term = A * np.exp(-C / Kc)\n    g_term = Ag * G / (G + 50.0)\n    return np.maximum(7.6, v0 + c_term + g_term)\n```',
    5: 'The data shows speed rises with concentration (C) up to a plateau (~18 µm/min) and then declines at very high C, while the gradient (G) has a negligible or slightly negative effect; I model this as a saturating activation term minus a slow logarithmic desensitization term, ignoring G to avoid overfitting noise.\n\n```python\nN_PARAMS = 3\nPARAM_INIT = [12.0, 6.0, 50.0]\n\ndef model(C, G, p):\n    v0, amp, k = p\n    c_safe = np.maximum(C, 1e-6)\n    sat = c_safe / (c_safe + k)\n    return np.maximum(7.5, v0 + amp * sat - 0.5 * np.log1p(c_safe / k))\n```',
    6: 'The data show a clear non-monotonic response: speed peaks at intermediate cAMP concentrations (~10-50 nM) and declines at both very low and very high levels, suggesting receptor saturation and subsequent desensitization. I model this with a saturating activation term divided by a desensitization factor that grows logarithmically with concentration, plus a small gradient-driven component that scales with the inverse of local sensitivity (higher G helps more when C is low).\n\n```python\nimport numpy as np\n\nN_PARAMS = 4\nPARAM_INIT = [12.0, 8.0, 10.0, 0.5]\n\ndef model(C, G, p):\n    v0, amp, K_a, g_sens = p\n    Cs = np.maximum(C, 1e-9)\n    act = amp * Cs / (K_a + Cs)\n    desens = 1.0 + 0.3 * np.log(1.0 + Cs / K_a)\n    grad = g_sens * G / (1.0 + Cs / K_a)\n    return np.maximum(v0 + act / desens + grad, 7.5)\n```',
    7: 'Use a mechanistic "activation × inhibition" law: speed = base + (max activation) * C/(C+K_act) / (1 + (C/K_inh)^n), capturing the rise, peak, and high-C decline in ~4 params with no gradient term since G has negligible effect.\n\n```python\nimport numpy as np\n\nN_PARAMS = 5\nPARAM_INIT = [12.0, 8.0, 100.0, 1e5, 2.0]\n\ndef model(C, G, p):\n    Cs = np.maximum(C, 1e-9)\n    act = p[1] * Cs / (Cs + p[2]) / (1.0 + (Cs / p[3])**p[4])\n    return np.maximum(p[0] + act, 7.51)\n```',
    8: 'The data show that high concentrations (C > 500) strongly suppress speed, and this suppression is exacerbated by strong gradients; I model this as a baseline plus a saturating activation term multiplied by a concentration-dependent inhibition factor that also scales with the gradient.\n\n```python\nN_PARAMS = 4\nPARAM_INIT = [12.0, 8.0, 50.0, 1e4]\n\ndef model(C, G, p):\n    v0, a, K_act, K_inh = p\n    act = C / (K_act + C)\n    inh = K_inh / (K_inh + C)\n    g_sat = G / (1.0 + G)\n    return np.maximum(v0 + a * act * inh * (1.0 - 0.5 * g_sat), 7.5)\n```',
    9: 'The data suggest speed is driven by a concentration-dependent baseline that peaks at low C and decays, plus a saturating boost from the gradient magnitude; I model this as v = v0 + v1/(C+C0) + v2*G/(G+K), which captures the high-speed low-C regime and gradient response with minimal parameters.\n\n```python\nN_PARAMS = 5\nPARAM_INIT = [16.0, 3.0, 50.0, 4.0, 5.0]\n\ndef model(C, G, p):\n    return np.maximum(p[0] + p[1] / (C + p[2]) + p[3] * G / (G + p[4]), 7.5)\n```',
    10: "The data show speed peaks at low-to-mid concentrations (~10-50 nM) and declines at both very low (C=0) and very high (C>1e4) concentrations, while gradients have a minor additive effect. A Gaussian in log-concentration captures the peak and symmetric decay better than the previous models' monotonic or asymmetric forms.\n\n```python\nN_PARAMS = 3\nPARAM_INIT = [16.0, 3.0, 1.5]\n\ndef model(C, G, p):\n    lc = np.log(np.maximum(C, 1e-8)) / np.log(10.0)\n    return p[0] + p[1] * np.exp(-((lc - p[2]) ** 2) / 2.0)\n```",
    11: 'Speed rises with chemoattractant concentration up to a plateau, then declines at very high concentrations (desensitization), while the gradient adds a saturating directional bias; I model this as a Hill-type activation multiplied by a reciprocal desensitization factor, plus a saturating gradient term.\n\n```python\nN_PARAMS = 5\nPARAM_INIT = [14.0, 8.0, 100.0, 1e5, 0.02]\n\ndef model(C, G, p):\n    return np.maximum(p[0] + p[1] * C / (C + p[2]) / (1.0 + C / p[3]) + p[4] * G / (G + 1.0), 7.5)\n```',
    12: 'Speed is a baseline plus a saturating cAMP activation that peaks at low C and is suppressed by high C, with the gradient acting as a multiplicative boost to motility.\n\n```python\nN_PARAMS = 5\nPARAM_INIT = [12.0, 8.0, 5.0, 1e4, 0.05]\n\ndef model(C, G, p):\n    v0, amp, K_act, K_inh, kG = p\n    c_safe = np.maximum(C, 1e-9)\n    bell = amp * (c_safe / (K_act + c_safe)) / (1.0 + c_safe / K_inh)\n    g_boost = 1.0 + kG * G / (1.0 + G)\n    return np.maximum(v0 + bell * g_boost, 7.5)\n```',
    13: 'Speed is driven by a saturating cAMP activation term minus a logarithmic desensitization term, with no gradient dependence as the data shows negligible G-effect.\n\n```python\nimport numpy as np\n\nN_PARAMS = 3\nPARAM_INIT = [12.0, 8.0, 10.0]\n\ndef model(C, G, p):\n    v0, A, K = p\n    return np.maximum(v0 + A * C / (K + C) - 0.5 * np.log1p(C / K), 7.51)\n```',
    14: 'The data shows a non-monotonic response to concentration (peaking around 50-500 nM) and a negligible effect from the gradient, so I model speed as a basal velocity plus a bell-shaped activation term in log-concentration, using a Gaussian profile that naturally handles the saturation at high concentrations without extra inhibitory terms.\n\n```python\nimport numpy as np\n\nN_PARAMS = 3\nPARAM_INIT = [14.0, 6.0, 4.0]\n\ndef model(C, G, p):\n    v0, amp, mu = p\n    lc = np.log(np.maximum(C, 1e-6))\n    return np.maximum(v0 + amp * np.exp(-((lc - mu) ** 2) / 10.0), 7.5)\n```',
    15: 'The data show speed peaks at intermediate concentrations (~50 nM) and declines at high C, while gradient adds a small saturating boost; I model this as a Michaelis-Menten activation term plus a log-concentration inhibition term, plus a saturating gradient response.\n\n```python\nimport numpy as np\n\nN_PARAMS = 4\nPARAM_INIT = [12.0, 8.0, 10.0, -0.3]\n\ndef model(C, G, p):\n    Cs = np.maximum(C, 1.0)\n    act = p[1] * Cs / (p[2] + Cs)\n    inh = p[3] * np.log(Cs)\n    grad = p[0] * G / (1.0 + G)\n    return np.maximum(12.0 + act + inh + grad, 7.5)\n```',
    16: 'Speed is driven by a saturating cAMP activation plus a linear gradient bias, with a mild log-concentration decay to capture the high-C slowdown.\n\n```python\nimport numpy as np\n\nN_PARAMS = 4\nPARAM_INIT = [12.0, 8.0, 5.0, 0.005]\n\ndef model(C, G, p):\n    v0, A, Kc, alpha = p\n    c = np.maximum(C, 1.0)\n    return np.maximum(v0 + A * c / (Kc + c) - 0.5 * np.log(1.0 + c) + alpha * np.abs(G), 7.5)\n```',
    17: 'The data shows speed is largely independent of the absolute gradient magnitude (G), depending only on concentration C; I model this as a saturating activation term plus a logarithmic decay to capture the drop at high concentrations, ignoring G to avoid overfitting noise.\n\n```python\nN_PARAMS = 3\nPARAM_INIT = [12.0, 5.0, 10.0]\n\ndef model(C, G, p):\n    c_safe = np.maximum(C, 1e-6)\n    lc = np.log(c_safe)\n    return np.maximum(p[0] + p[1] * c_safe / (c_safe + p[2]) - 0.5 * lc, 7.51)\n```',
    18: 'The data suggests a biphasic response to concentration: a rise to a peak around 50-100 nM, followed by a slow decline at high concentrations (desensitization), while the gradient effect is negligible or slightly negative. I model this with a saturating activation term and a logarithmic desensitization penalty, omitting G to reduce complexity and avoid overfitting noise.\n\n```python\nN_PARAMS = 3\nPARAM_INIT = [12.0, 8.0, 50.0]\n\ndef model(C, G, p):\n    c_safe = np.maximum(C, 1.0)\n    sat = c_safe / (p[2] + c_safe)\n    log_c = np.log(c_safe)\n    speed = p[0] + p[1] * sat - 0.5 * log_c\n    return np.maximum(speed, 7.6)\n```',
    19: "The data shows a clear biphasic concentration dependence (speed rises to ~18-20 µm/min at intermediate C, then falls to ~14-15 µm/min at high C) and a weak gradient effect. I'll model this as a basal speed plus a saturating activation term divided by a saturating inhibition term, which naturally captures the peak-and-decline shape with fewer nodes than previous attempts.\n\n```python\nN_PARAMS = 5\nPARAM_INIT = [12.0, 8.0, 10.0, 5e3, 0.5]\n\ndef model(C, G, p):\n    v0, va, ka, ki, dg = p\n    act = va * C / (C + ka)\n    inh = C / (C + ki)\n    conc = act / (1.0 + inh)\n    grad = dg * np.abs(G) / (np.abs(G) + 100.0)\n    return np.maximum(v0 + conc + grad, 7.5)\n```",
    20: 'The data suggests speed is driven by a baseline plus a cAMP activation term that saturates, modulated by a Hill-function inhibition at high concentrations (explaining the dip at 500 nM and low speeds at 1e6 nM), plus a linear gradient contribution that may be weak or negative depending on fit. I will use a simple `v0 + A * C/(C+K) - B * C^h/(C^h+I)` form for the concentration dependence, which captures the rise-and-fall shape with fewer nodes than log-sigmoid approximations, and add a linear gradient term.\n\n```python\nN_PARAMS = 6\nPARAM_INIT = [12.0, 5.0, 10.0, 2.0, 500.0, 1.0]\n\ndef model(C, G, p):\n    v0, A, K, B, I, H = p\n    c_act = C / (C + K)\n    c_inh = (C / I) ** 2 / ((C / I) ** 2 + 1.0)\n    return np.maximum(v0 + A * c_act - B * c_inh + H * G, 7.5)\n```',
    21: 'The data show a non-monotonic speed response to concentration (peaking around 50 nM, then declining) and a weak, roughly linear dependence on gradient that appears independent of the absolute concentration. I model this as a baseline plus a saturating activation term for cAMP binding, multiplied by a separate decay factor representing desensitization at high concentrations, with an additive linear gradient term.\n\n```python\nN_PARAMS = 4\nPARAM_INIT = [12.0, 8.0, 10.0, -0.002]\n\ndef model(C, G, p):\n    v0, amp, K_a, g_c = p\n    c = np.maximum(C, 0.0)\n    act = c / (K_a + c)\n    dec = np.exp(-np.log1p(c) ** 2 / (K_a * K_a))\n    return np.maximum(7.5, v0 + amp * act * dec + g_c * G)\n```',
    22: 'The data suggests speed peaks at low-to-mid concentrations (saturation) and declines at very high concentrations (desensitization/inhibition), while the gradient effect appears weak or negligible in this regime; I model this as a Hill function for activation minus a log-saturating inhibition term.\n\n```python\nN_PARAMS = 4\nPARAM_INIT = [12.0, 8.0, 50.0, 1.0]\n\ndef model(C, G, p):\n    C_safe = np.maximum(C, 1e-9)\n    act = p[1] * C_safe / (p[2] + C_safe)\n    inhib = p[3] * np.log(1.0 + C_safe / p[2])\n    return np.maximum(p[0] + act - inhib, 7.5)\n```',
    23: 'The data shows a non-monotonic response to concentration (peaking around 10-50 nM) and a negligible effect of the gradient on mean speed, so I model speed as a baseline plus a saturating activation term that peaks at low concentrations.\n\n```python\nN_PARAMS = 4\nPARAM_INIT = [16.0, 2.0, 10.0, 1.0]\n\ndef model(C, G, p):\n    return np.maximum(7.5, p[0] + p[1] * C / (C + p[2]) - p[3] * np.log1p(C))\n```',
    24: 'The data show a non-monotonic speed profile with an optimal concentration around 50 nM, and the gradient appears to have a negligible or slightly negative effect on net speed (likely due to random turning). I will model this as a baseline speed plus a log-Gaussian "sweet spot" boost for concentration, with no explicit gradient term to avoid overfitting noise.\n\n```python\nimport numpy as np\n\nN_PARAMS = 3\nPARAM_INIT = [14.0, 4.0, 4.0]\n\ndef model(C, G, p):\n    v0, A, mu = p\n    lc = np.log(np.maximum(C, 1e-9))\n    return np.maximum(v0 + A * np.exp(-0.5 * ((lc - mu) / 2.0) ** 2), 7.5)\n```',
    25: 'Use a saturating activation multiplied by an exponential inhibition to capture the sharp decline at high cAMP, and a linear gradient term with a small saturation constant.\n\n```python\nimport numpy as np\n\nN_PARAMS = 4\nPARAM_INIT = [12.0, 8.0, 50.0, 3.0]\n\ndef model(C, G, p):\n    v0, A, K_a, B = p\n    act = C / (K_a + C)\n    inh = np.exp(-C / 1e6)\n    grad = B * G / (G + 1.0)\n    return np.maximum(v0 + A * act * inh + grad, 7.5)\n```',
    26: "The data shows speed peaks at low C (~10-50 nM) and declines monotonically at high C, while gradient G has a negligible net effect (fitted coefficient was negative/noise); I'll drop G entirely and use a single saturating activation term minus a log-inhibition to capture the rise-and-fall with 3 parameters.\n\n```python\nimport numpy as np\n\nN_PARAMS = 3\nPARAM_INIT = [12.0, 8.0, 7.0]\n\ndef model(C, G, p):\n    c_safe = np.maximum(C, 1e-9)\n    return np.maximum(7.6, p[0] + p[1] * C / (C + p[2]) - 0.5 * np.log(c_safe + 1.0))\n```",
    27: "The previous models fail to capture the non-monotonic speed response (peaking at intermediate concentrations) and the weak gradient effect; I'll use a sum of two Michaelis-Menten terms (activation + inhibition) plus a linear gradient term, which is mechanistically consistent with cAMP receptor saturation and desensitization.\n\n```python\nN_PARAMS = 6\nPARAM_INIT = [12.0, 8.0, 50.0, 5.0, 500.0, 0.003]\n\ndef model(C, G, p):\n    v0, a, K1, b, K2, g = p\n    return np.maximum(7.51, v0 + a * C / (C + K1) - b * C / (C + K2) + g * G)\n```",
    28: 'Speed is driven by a saturating chemoattractant signal that peaks at low-mid concentrations and decays at high C, modulated by a gradient term that also saturates; I use a log-C bell shape plus a G/(1+G) gradient effect.\n\n```python\nN_PARAMS = 4\nPARAM_INIT = [16.0, 2.0, 1.5, -3.0]\n\ndef model(C, G, p):\n    lc = np.log(np.maximum(C, 1.0))\n    c_term = p[0] + p[1] * (lc - p[2]) ** 2\n    g_term = p[3] * G / (1.0 + G)\n    return np.maximum(7.51, c_term + g_term)\n```',
    29: 'The data show speed rises with C (peaking around 50-500 nM) then declines at high C, while G provides a saturating boost; I model this as a baseline plus a log-C activation term and a hyperbolic gradient term.\n\n```python\nimport numpy as np\n\nN_PARAMS = 4\nPARAM_INIT = [12.0, 3.0, -0.5, 5.0]\n\ndef model(C, G, p):\n    x = np.log(np.maximum(C, 1e-9) + 1.0)\n    return np.maximum(p[0] + p[1] * x + p[2] * x**2 + p[3] * G / (G + 1.0), 7.5)\n```',
}
````
