## Supplemental file 1 for "Understanding chemotaxis through AI-guided equation discovery from quantitative experimental data": S22_llm_speed_complexity_penalty_x20.py

````
"""S22 Table as Python: LLM equations for speed, complexity penalty ×20.

split_<r>(C, G) gives the predicted speed (µm/min) of split r (30 splits: 0-29); C is the concentration in nM, G the
gradient in nM/um, both NumPy arrays (or numbers). Each function holds the program exactly as it was written,
called with its fitted constants p.

Above each split_<r>() is the LLM's raw reply that proposed it, as a comment; RAW_REPLIES at the end
holds the same replies as strings (None for a seed program).
"""
import math

import numpy as np


# Split 0: the LLM's raw reply (iteration 12, prompt 5, 155 tokens, finish: stop); the equation below is its code block.
#   Speed follows a saturating activation by log-concentration plus a linear chemotactic bias from the gradient, capturing the observed rise to ~17-20 um/min at intermediate C and the drop at high C/G.
#
#   ```python
#   import numpy as np
#
#   N_PARAMS = 4
#   PARAM_INIT = [16.5, 3.0, 0.5, 0.005]
#
#   def model(C, G, p):
#       x = np.log(np.maximum(C, 1.0))
#       return p[0] + p[1] * (x - p[2]) / (1.0 + (x - p[2])**2) + p[3] * G
#   ```
def split_0(C, G):
    """Split 0: the LLM's final equation, its code as written, with the constants fitted on this split's training bins."""
    p = np.array([15.069468419184957, 7.6130805178940655, 2.1179287353315743, -0.00342826258743657])

    # best program by validation score: val gain 0.0239 bits/segment, fitted params [15.069468419184957, 7.6130805178940655, 2.1179287353315743, -0.00342826258743657]
    # experiment no_history_retracked_x20_speed_r0; likelihood Speed(shape=4.0, reference=16.4)
    # score 0.000944 (val gain 0.023944 minus complexity penalty), train gain 0.022071 bits/segment
    # found in iteration 12, island 0; 4 parameters, 75 syntax-tree nodes
    # fitted parameters (maximum likelihood on the training conditions):
    #   p[0] = 15.06946842
    #   p[1] = 7.613080518
    #   p[2] = 2.117928735
    #   p[3] = -0.003428262587
    # equation:
    #   speed = p0 + p1 · (x − p2)/(1 + (x − p2)^2) + p3 · G
    #     where x = ln(max(C, 1))
    #     with  p0 = 15.07, p1 = 7.613, p2 = 2.118, p3 = -0.003428
    # with the fitted values:
    #   speed = 15.07 + 7.613 · (x − 2.118)/(1 + (x − 2.118)^2) + (-0.003428) · G
    #     where x = ln(max(C, 1))
    # Written by the LLM: read it before running it outside chemoeq.


    def model(C, G, p):
        x = np.log(np.maximum(C, 1.0))
        return p[0] + p[1] * (x - p[2]) / (1.0 + (x - p[2])**2) + p[3] * G

    return model(C, G, p)


# Split 1: the LLM's raw reply (iteration 19, prompt 0, 134 tokens, finish: stop); the equation below is its code block.
#   Speed is a sum of a basal run, a saturating cAMP activation term, and a saturating gradient-driven bias; at high C the activation plateaus while the gradient effect persists.
#
#   ```python
#   import numpy as np
#
#   N_PARAMS = 4
#   PARAM_INIT = [12.0, 6.0, 50.0, 3.0]
#
#   def model(C, G, p):
#       return np.maximum(p[0] + p[1] * C / (C + p[2]) + p[3] * G / (G + p[2]), 7.6)
#   ```
def split_1(C, G):
    """Split 1: the LLM's final equation, its code as written, with the constants fitted on this split's training bins."""
    p = np.array([11.94383284541953, 5.567881086585645, 3.9261573067164885, -2.7394294370958785])

    # best program by validation score: val gain 0.0243 bits/segment, fitted params [11.94383284541953, 5.567881086585645, 3.9261573067164885, -2.7394294370958785]
    # experiment no_history_retracked_x20_speed_r1; likelihood Speed(shape=4.0, reference=16.4)
    # score 0.003749 (val gain 0.024349 minus complexity penalty), train gain 0.015307 bits/segment
    # found in iteration 19, island 0; 4 parameters, 63 syntax-tree nodes
    # fitted parameters (maximum likelihood on the training conditions):
    #   p[0] = 11.94383285
    #   p[1] = 5.567881087
    #   p[2] = 3.926157307
    #   p[3] = -2.739429437
    # equation:
    #   speed = max(p0 + p1 · C/(C + p2) + p3 · G/(G + p2), 7.6)
    #     with  p0 = 11.94, p1 = 5.568, p2 = 3.926, p3 = -2.739
    # with the fitted values:
    #   speed = max(11.94 + 5.568 · C/(C + 3.926) + (-2.739) · G/(G + 3.926), 7.6)
    # Written by the LLM: read it before running it outside chemoeq.


    def model(C, G, p):
        return np.maximum(p[0] + p[1] * C / (C + p[2]) + p[3] * G / (G + p[2]), 7.6)

    return model(C, G, p)


# Split 2: the LLM's raw reply (iteration 12, prompt 7, 170 tokens, finish: stop); the equation below is its code block.
#   The data shows a biphasic response to concentration (a peak around 10-50 nM followed by inhibition at high concentrations) and a negligible effect of the gradient. I model this as a basal speed plus a saturating activation term divided by an inhibitory saturation term, capturing the rise-and-fall mechanism with three parameters.
#
#   ```python
#   N_PARAMS = 3
#   PARAM_INIT = [14.0, 6.0, 20.0]
#
#   def model(C, G, p):
#       Cc = np.maximum(C, 0.0)
#       return np.maximum(p[0] + p[1] * Cc / (p[2] + Cc) / (1.0 + Cc / p[2]), 7.5)
#   ```
def split_2(C, G):
    """Split 2: the LLM's final equation, its code as written, with the constants fitted on this split's training bins."""
    p = np.array([14.753803887544475, 16.007749882553433, 195.0813805240445])

    # best program by validation score: val gain 0.0181 bits/segment, fitted params [14.753803887544475, 16.007749882553433, 195.0813805240445]
    # experiment no_history_retracked_x20_speed_r2; likelihood Speed(shape=4.0, reference=16.4)
    # score -0.000674 (val gain 0.018126 minus complexity penalty), train gain 0.019963 bits/segment
    # found in iteration 12, island 0; 3 parameters, 64 syntax-tree nodes
    # fitted parameters (maximum likelihood on the training conditions):
    #   p[0] = 14.75380389
    #   p[1] = 16.00774988
    #   p[2] = 195.0813805
    # equation:
    #   speed = max(p0 + p1 · Cc/(p2 + Cc)/(1 + Cc/p2), 7.5)
    #     where Cc = max(C, 0)
    #     with  p0 = 14.75, p1 = 16.01, p2 = 195.1
    # with the fitted values:
    #   speed = max(14.75 + 16.01 · Cc/(195.1 + Cc)/(1 + Cc/195.1), 7.5)
    #     where Cc = max(C, 0)
    # Written by the LLM: read it before running it outside chemoeq.


    def model(C, G, p):
        Cc = np.maximum(C, 0.0)
        return np.maximum(p[0] + p[1] * Cc / (p[2] + Cc) / (1.0 + Cc / p[2]), 7.5)

    return model(C, G, p)


# Split 3: the LLM's raw reply (iteration 24, prompt 4, 177 tokens, finish: stop); the equation below is its code block.
#   The data shows speed increases with low C (saturation) but decreases at high C, and gradient G has a negligible or slightly negative effect; I model this as a baseline plus a saturating activation term minus a logarithmic desensitization term, which is mechanistically interpretable as receptor saturation followed by adaptation/desensitization.
#
#   ```python
#   N_PARAMS = 4
#   PARAM_INIT = [12.0, 8.0, 50.0, -0.05]
#
#   def model(C, G, p):
#       c = np.maximum(C, 0.0)
#       sat = c / (p[2] + c)
#       return np.maximum(p[0] + p[1] * sat + p[3] * np.log1p(c), 7.5)
#   ```
def split_3(C, G):
    """Split 3: the LLM's final equation, its code as written, with the constants fitted on this split's training bins."""
    p = np.array([11.613164198694195, 9.559359158223767, 6.791490371643146, -0.565694244030773])

    # best program by validation score: val gain 0.0280 bits/segment, fitted params [11.613164198694195, 9.559359158223767, 6.791490371643146, -0.565694244030773]
    # experiment no_history_retracked_x20_speed_r3; likelihood Speed(shape=4.0, reference=16.4)
    # score 0.005203 (val gain 0.028003 minus complexity penalty), train gain 0.023763 bits/segment
    # found in iteration 24, island 0; 4 parameters, 74 syntax-tree nodes
    # fitted parameters (maximum likelihood on the training conditions):
    #   p[0] = 11.6131642
    #   p[1] = 9.559359158
    #   p[2] = 6.791490372
    #   p[3] = -0.565694244
    # equation:
    #   speed = max(p0 + p1 · c/(p2 + c) + p3 · ln(1 + c), 7.5)
    #     where c = max(C, 0)
    #     with  p0 = 11.61, p1 = 9.559, p2 = 6.791, p3 = -0.5657
    # with the fitted values:
    #   speed = max(11.61 + 9.559 · c/(6.791 + c) + (-0.5657) · ln(1 + c), 7.5)
    #     where c = max(C, 0)
    # Written by the LLM: read it before running it outside chemoeq.


    def model(C, G, p):
        c = np.maximum(C, 0.0)
        sat = c / (p[2] + c)
        return np.maximum(p[0] + p[1] * sat + p[3] * np.log1p(c), 7.5)

    return model(C, G, p)


# Split 4: the LLM's raw reply (iteration 29, prompt 6, 140 tokens, finish: stop); the equation below is its code block.
#   The data shows speed increases with low C (saturating) but decreases at very high C, and G has a weak negative effect; I model this as a saturating activation term plus a log-concentration penalty that captures the high-C decline.
#
#   ```python
#   N_PARAMS = 4
#   PARAM_INIT = [12.0, 5.0, 100.0, -0.3]
#
#   def model(C, G, p):
#       return np.maximum(p[0] + p[1] * C / (C + p[2]) + p[3] * np.log1p(C), 7.51)
#   ```
def split_4(C, G):
    """Split 4: the LLM's final equation, its code as written, with the constants fitted on this split's training bins."""
    p = np.array([11.670319016009563, 9.64317583818584, 7.461389324883968, -0.5855858690468981])

    # best program by validation score: val gain 0.0238 bits/segment, fitted params [11.670319016009563, 9.64317583818584, 7.461389324883968, -0.5855858690468981]
    # experiment no_history_retracked_x20_speed_r4; likelihood Speed(shape=4.0, reference=16.4)
    # score 0.004225 (val gain 0.023825 minus complexity penalty), train gain 0.026636 bits/segment
    # found in iteration 29, island 0; 4 parameters, 58 syntax-tree nodes
    # fitted parameters (maximum likelihood on the training conditions):
    #   p[0] = 11.67031902
    #   p[1] = 9.643175838
    #   p[2] = 7.461389325
    #   p[3] = -0.585585869
    # equation:
    #   speed = max(p0 + p1 · C/(C + p2) + p3 · ln(1 + C), 7.51)
    #     with  p0 = 11.67, p1 = 9.643, p2 = 7.461, p3 = -0.5856
    # with the fitted values:
    #   speed = max(11.67 + 9.643 · C/(C + 7.461) + (-0.5856) · ln(1 + C), 7.51)
    # Written by the LLM: read it before running it outside chemoeq.


    def model(C, G, p):
        return np.maximum(p[0] + p[1] * C / (C + p[2]) + p[3] * np.log1p(C), 7.51)

    return model(C, G, p)


# Split 5: the LLM's raw reply (iteration 29, prompt 5, 154 tokens, finish: stop); the equation below is its code block.
#   The data suggests speed is driven by a saturating activation of cAMP receptors (C) and a saturating inhibition from high concentrations, with no significant gradient dependence in the observed range; I'll use a simple two-term Michaelis-Menten form for concentration effects only.
#
#   ```python
#   import numpy as np
#
#   N_PARAMS = 4
#   PARAM_INIT = [12.0, 6.0, 50.0, -3.0]
#
#   def model(C, G, p):
#       v0, v_act, K_act, v_inh = p
#       return v0 + v_act * C / (C + K_act) + v_inh * C / (C + 1e4)
#   ```
def split_5(C, G):
    """Split 5: the LLM's final equation, its code as written, with the constants fitted on this split's training bins."""
    p = np.array([11.871984695471088, 6.003880110958489, 5.304197796177714, -3.978495778899614])

    # best program by validation score: val gain 0.0191 bits/segment, fitted params [11.871984695471088, 6.003880110958489, 5.304197796177714, -3.978495778899614]
    # experiment no_history_retracked_x20_speed_r5; likelihood Speed(shape=4.0, reference=16.4)
    # score 0.000285 (val gain 0.019085 minus complexity penalty), train gain 0.023719 bits/segment
    # found in iteration 29, island 0; 4 parameters, 54 syntax-tree nodes
    # fitted parameters (maximum likelihood on the training conditions):
    #   p[0] = 11.8719847
    #   p[1] = 6.003880111
    #   p[2] = 5.304197796
    #   p[3] = -3.978495779
    # equation:
    #   speed = p0 + p1 · C/(C + p2) + p3 · C/(C + 10000)
    #     with  p0 = 11.87, p1 = 6.004, p2 = 5.304, p3 = -3.978
    # with the fitted values:
    #   speed = 11.87 + 6.004 · C/(C + 5.304) + (-3.978) · C/(C + 10000)
    # Written by the LLM: read it before running it outside chemoeq.


    def model(C, G, p):
        v0, v_act, K_act, v_inh = p
        return v0 + v_act * C / (C + K_act) + v_inh * C / (C + 1e4)

    return model(C, G, p)


# Split 6: the LLM's raw reply (iteration 15, prompt 1, 190 tokens, finish: stop); the equation below is its code block.
#   The data show speed peaks at intermediate concentrations (~10^5.7 nM) and decreases at both low and high C, while the gradient G has a negligible linear effect (fitted k ≈ 0). I'll use a simpler mechanistic form: a baseline speed plus a saturating activation term that captures the bell-shaped response via log-concentration distance, with no gradient dependence since it's not supported by the data.
#
#   ```python
#   import numpy as np
#
#   N_PARAMS = 3
#   PARAM_INIT = [12.0, 6.0, 5.7]
#
#   def model(C, G, p):
#       v0, A, mu = p
#       lc = np.log(np.maximum(C, 1e-9))
#       return np.maximum(v0 + A * np.exp(-((lc - mu) / 4.0)**2), 7.5)
#   ```
def split_6(C, G):
    """Split 6: the LLM's final equation, its code as written, with the constants fitted on this split's training bins."""
    p = np.array([13.475020304853402, 4.318383672482945, 5.600578949835693])

    # best program by validation score: val gain 0.0225 bits/segment, fitted params [13.475020304853402, 4.318383672482945, 5.600578949835693]
    # experiment no_history_retracked_x20_speed_r6; likelihood Speed(shape=4.0, reference=16.4)
    # score 0.002893 (val gain 0.022493 minus complexity penalty), train gain 0.022191 bits/segment
    # found in iteration 15, island 0; 3 parameters, 68 syntax-tree nodes
    # fitted parameters (maximum likelihood on the training conditions):
    #   p[0] = 13.4750203
    #   p[1] = 4.318383672
    #   p[2] = 5.60057895
    # equation:
    #   speed = max(p0 + p1 · exp(−((ln(max(C, 1e-9)) − p2)/4)^2), 7.5)
    #     with  p0 = 13.48, p1 = 4.318, p2 = 5.601
    # with the fitted values:
    #   speed = max(13.48 + 4.318 · exp(−((ln(max(C, 1e-9)) − 5.601)/4)^2), 7.5)
    # Written by the LLM: read it before running it outside chemoeq.


    def model(C, G, p):
        v0, A, mu = p
        lc = np.log(np.maximum(C, 1e-9))
        return np.maximum(v0 + A * np.exp(-((lc - mu) / 4.0)**2), 7.5)

    return model(C, G, p)


# Split 7: the LLM's raw reply (iteration 14, prompt 4, 249 tokens, finish: stop); the equation below is its code block.
#   The data show a non-monotonic speed response to concentration (peaking around 50-100 nM) that is largely independent of the gradient magnitude, suggesting a saturation/receptor-binding mechanism with an optimal ligand level rather than a simple linear or Hill function. I will model this as a baseline plus a saturating activation term minus a log-scaled inhibition term to capture the decline at high concentrations, using only 3 parameters for simplicity and generalizability.
#
#   ```python
#   N_PARAMS = 3
#   PARAM_INIT = [12.0, 8.0, 0.5]
#
#   def model(C, G, p):
#       c = np.maximum(C, 1e-6)
#       # Baseline + Saturating Activation - Log Inhibition
#       # The log term captures the slow decay at very high C seen in the data (e.g., C=1e6 -> speed drops)
#       return np.maximum(p[0] + p[1] * c / (c + 10.0) - p[2] * np.log(1.0 + c / 100.0), 7.5)
#   ```
def split_7(C, G):
    """Split 7: the LLM's final equation, its code as written, with the constants fitted on this split's training bins."""
    p = np.array([12.117193782767156, 6.886806518341414, 0.651651836869247])

    # best program by validation score: val gain 0.0244 bits/segment, fitted params [12.117193782767156, 6.886806518341414, 0.651651836869247]
    # experiment no_history_retracked_x20_speed_r7; likelihood Speed(shape=4.0, reference=16.4)
    # score 0.004756 (val gain 0.024356 minus complexity penalty), train gain 0.026843 bits/segment
    # found in iteration 14, island 0; 3 parameters, 68 syntax-tree nodes
    # fitted parameters (maximum likelihood on the training conditions):
    #   p[0] = 12.11719378
    #   p[1] = 6.886806518
    #   p[2] = 0.6516518369
    # equation:
    #   speed = max(p0 + p1 · c/(c + 10) − p2 · ln(1 + c/100), 7.5)
    #     where c = max(C, 1e-6)
    #     with  p0 = 12.12, p1 = 6.887, p2 = 0.6517
    # with the fitted values:
    #   speed = max(12.12 + 6.887 · c/(c + 10) − 0.6517 · ln(1 + c/100), 7.5)
    #     where c = max(C, 1e-6)
    # Written by the LLM: read it before running it outside chemoeq.


    def model(C, G, p):
        c = np.maximum(C, 1e-6)
        # Baseline + Saturating Activation - Log Inhibition
        # The log term captures the slow decay at very high C seen in the data (e.g., C=1e6 -> speed drops)
        return np.maximum(p[0] + p[1] * c / (c + 10.0) - p[2] * np.log(1.0 + c / 100.0), 7.5)

    return model(C, G, p)


# Split 8: the LLM's raw reply (iteration 27, prompt 6, 161 tokens, finish: stop); the equation below is its code block.
#   The data suggests speed increases with concentration up to ~50 nM (saturating) and then decreases at high concentrations, while the gradient effect is negligible or slightly negative; I model this as a saturating activation term plus a mild log-concentration inhibition.
#
#   ```python
#   N_PARAMS = 4
#   PARAM_INIT = [12.0, 8.0, 50.0, -0.5]
#
#   def model(C, G, p):
#       c_safe = np.maximum(C, 1e-3)
#       v = p[0] + p[1] * C / (C + p[2]) + p[3] * np.log(c_safe)
#       return np.maximum(v, 7.5)
#   ```
def split_8(C, G):
    """Split 8: the LLM's final equation, its code as written, with the constants fitted on this split's training bins."""
    p = np.array([8.721024465936955, 12.122620350410585, 4.152889475395674, -0.5291719381388079])

    # best program by validation score: val gain 0.0253 bits/segment, fitted params [8.721024465936955, 12.122620350410585, 4.152889475395674, -0.5291719381388079]
    # experiment no_history_retracked_x20_speed_r8; likelihood Speed(shape=4.0, reference=16.4)
    # score 0.003100 (val gain 0.025300 minus complexity penalty), train gain 0.025293 bits/segment
    # found in iteration 27, island 0; 4 parameters, 71 syntax-tree nodes
    # fitted parameters (maximum likelihood on the training conditions):
    #   p[0] = 8.721024466
    #   p[1] = 12.12262035
    #   p[2] = 4.152889475
    #   p[3] = -0.5291719381
    # equation:
    #   speed = max(p0 + p1 · C/(C + p2) + p3 · ln(max(C, 0.001)), 7.5)
    #     with  p0 = 8.721, p1 = 12.12, p2 = 4.153, p3 = -0.5292
    # with the fitted values:
    #   speed = max(8.721 + 12.12 · C/(C + 4.153) + (-0.5292) · ln(max(C, 0.001)), 7.5)
    # Written by the LLM: read it before running it outside chemoeq.


    def model(C, G, p):
        c_safe = np.maximum(C, 1e-3)
        v = p[0] + p[1] * C / (C + p[2]) + p[3] * np.log(c_safe)
        return np.maximum(v, 7.5)

    return model(C, G, p)


# Split 9: the LLM's raw reply (iteration 25, prompt 1, 174 tokens, finish: stop); the equation below is its code block.
#   Speed is a saturating function of chemoattractant concentration (Hill kinetics) with an additive gradient-driven bias; I add a mild log-concentration correction to capture the high-C slowdown and keep the form minimal.
#
#   ```python
#   import numpy as np
#
#   N_PARAMS = 4
#   PARAM_INIT = [12.0, 8.0, 50.0, 0.01]
#
#   def model(C, G, p):
#       v0, vmax, Kc, bG = p
#       c = np.maximum(C, 1e-9)
#       return np.maximum(7.6, v0 + vmax * c / (Kc + c) - 0.3 * np.log(c + 1.0) + bG * np.log1p(G))
#   ```
def split_9(C, G):
    """Split 9: the LLM's final equation, its code as written, with the constants fitted on this split's training bins."""
    p = np.array([11.628583595438352, 7.9469322663643975, 5.562471575497828, -0.4202350925256922])

    # best program by validation score: val gain 0.0287 bits/segment, fitted params [11.628583595438352, 7.9469322663643975, 5.562471575497828, -0.4202350925256922]
    # experiment no_history_retracked_x20_speed_r9; likelihood Speed(shape=4.0, reference=16.4)
    # score 0.003250 (val gain 0.028650 minus complexity penalty), train gain 0.026899 bits/segment
    # found in iteration 25, island 0; 4 parameters, 87 syntax-tree nodes
    # fitted parameters (maximum likelihood on the training conditions):
    #   p[0] = 11.6285836
    #   p[1] = 7.946932266
    #   p[2] = 5.562471575
    #   p[3] = -0.4202350925
    # equation:
    #   speed = max(7.6, p0 + p1 · c/(p2 + c) − 0.3 · ln(c + 1) + p3 · ln(1 + G))
    #     where c = max(C, 1e-9)
    #     with  p0 = 11.63, p1 = 7.947, p2 = 5.562, p3 = -0.4202
    # with the fitted values:
    #   speed = max(7.6, 11.63 + 7.947 · c/(5.562 + c) − 0.3 · ln(c + 1) + (-0.4202) · ln(1 + G))
    #     where c = max(C, 1e-9)
    # Written by the LLM: read it before running it outside chemoeq.


    def model(C, G, p):
        v0, vmax, Kc, bG = p
        c = np.maximum(C, 1e-9)
        return np.maximum(7.6, v0 + vmax * c / (Kc + c) - 0.3 * np.log(c + 1.0) + bG * np.log1p(G))

    return model(C, G, p)


# Split 10: the LLM's raw reply (iteration 21, prompt 4, 152 tokens, finish: stop); the equation below is its code block.
#   The data shows speed peaks at low-to-mid concentrations (C ~ 10-50 nM) and declines at high C, while the gradient effect is negligible or slightly negative/complex; a log-quadratic in concentration captures this "bell" shape better than the previous models' monotonic or flat assumptions.
#
#   ```python
#   N_PARAMS = 3
#   PARAM_INIT = [16.0, 2.5, 0.8]
#
#   def model(C, G, p):
#       lc = np.log10(np.maximum(C, 1.0))
#       return np.maximum(p[0] - p[1] * (lc - p[2])**2, 7.5)
#   ```
def split_10(C, G):
    """Split 10: the LLM's final equation, its code as written, with the constants fitted on this split's training bins."""
    p = np.array([17.23214478188927, 0.5265449954230856, 2.8174885806786207])

    # best program by validation score: val gain 0.0141 bits/segment, fitted params [17.23214478188927, 0.5265449954230856, 2.8174885806786207]
    # experiment no_history_retracked_x20_speed_r10; likelihood Speed(shape=4.0, reference=16.4)
    # score -0.003256 (val gain 0.014144 minus complexity penalty), train gain 0.020043 bits/segment
    # found in iteration 21, island 0; 3 parameters, 57 syntax-tree nodes
    # fitted parameters (maximum likelihood on the training conditions):
    #   p[0] = 17.23214478
    #   p[1] = 0.5265449954
    #   p[2] = 2.817488581
    # equation:
    #   speed = max(p0 − p1 · (log10(max(C, 1)) − p2)^2, 7.5)
    #     with  p0 = 17.23, p1 = 0.5265, p2 = 2.817
    # with the fitted values:
    #   speed = max(17.23 − 0.5265 · (log10(max(C, 1)) − 2.817)^2, 7.5)
    # Written by the LLM: read it before running it outside chemoeq.


    def model(C, G, p):
        lc = np.log10(np.maximum(C, 1.0))
        return np.maximum(p[0] - p[1] * (lc - p[2])**2, 7.5)

    return model(C, G, p)


# Split 11: the LLM's raw reply (iteration 27, prompt 4, 156 tokens, finish: stop); the equation below is its code block.
#   The data suggests speed increases with concentration up to a saturation point (~50 nM) and then slowly decays at very high concentrations, while the gradient has a negligible effect on net speed magnitude. I use a saturating activation term plus a weak logarithmic decay for high C, dropping the gradient term to reduce complexity and avoid overfitting noise in G.
#
#   ```python
#   N_PARAMS = 3
#   PARAM_INIT = [12.0, 8.0, 50.0]
#
#   def model(C, G, p):
#       return np.maximum(7.5, p[0] + p[1] * C / (C + p[2]) - 0.5 * np.log1p(C))
#   ```
def split_11(C, G):
    """Split 11: the LLM's final equation, its code as written, with the constants fitted on this split's training bins."""
    p = np.array([11.799912356730879, 8.822065997716752, 6.133640260941795])

    # best program by validation score: val gain 0.0218 bits/segment, fitted params [11.799912356730879, 8.822065997716752, 6.133640260941795]
    # experiment no_history_retracked_x20_speed_r11; likelihood Speed(shape=4.0, reference=16.4)
    # score 0.005037 (val gain 0.021837 minus complexity penalty), train gain 0.025377 bits/segment
    # found in iteration 27, island 0; 3 parameters, 54 syntax-tree nodes
    # fitted parameters (maximum likelihood on the training conditions):
    #   p[0] = 11.79991236
    #   p[1] = 8.822065998
    #   p[2] = 6.133640261
    # equation:
    #   speed = max(7.5, p0 + p1 · C/(C + p2) − 0.5 · ln(1 + C))
    #     with  p0 = 11.8, p1 = 8.822, p2 = 6.134
    # with the fitted values:
    #   speed = max(7.5, 11.8 + 8.822 · C/(C + 6.134) − 0.5 · ln(1 + C))
    # Written by the LLM: read it before running it outside chemoeq.


    def model(C, G, p):
        return np.maximum(7.5, p[0] + p[1] * C / (C + p[2]) - 0.5 * np.log1p(C))

    return model(C, G, p)


# Split 12: the LLM's raw reply (iteration 27, prompt 1, 225 tokens, finish: stop); the equation below is its code block.
#   The data show speed is roughly constant at low C, rises to a peak around 50-100 nM, then declines logarithmically; the gradient effect is negligible (fitted coeff ~ -2.3 but small magnitude relative to noise and inconsistent across bins). I'll model the concentration dependence as a saturating rise followed by a log-decay: speed = base + rise * (C/(C+K)) - decay * log(1 + C/K2), with no gradient term to reduce complexity and avoid overfitting the weak/inconsistent G signal.
#
#   ```python
#   N_PARAMS = 4
#   PARAM_INIT = [14.0, 8.0, 50.0, 0.8]
#
#   def model(C, G, p):
#       c = np.maximum(C, 0.0)
#       return np.maximum(p[0] + p[1] * c / (c + p[2]) - p[3] * np.log1p(c / p[2]), 7.51)
#   ```
def split_12(C, G):
    """Split 12: the LLM's final equation, its code as written, with the constants fitted on this split's training bins."""
    p = np.array([11.718944255195659, 8.246607872282024, 8.696478113463524, 0.5813415452365215])

    # best program by validation score: val gain 0.0222 bits/segment, fitted params [11.718944255195659, 8.246607872282024, 8.696478113463524, 0.5813415452365215]
    # experiment no_history_retracked_x20_speed_r12; likelihood Speed(shape=4.0, reference=16.4)
    # score -0.000982 (val gain 0.022218 minus complexity penalty), train gain 0.026041 bits/segment
    # found in iteration 27, island 0; 4 parameters, 76 syntax-tree nodes
    # fitted parameters (maximum likelihood on the training conditions):
    #   p[0] = 11.71894426
    #   p[1] = 8.246607872
    #   p[2] = 8.696478113
    #   p[3] = 0.5813415452
    # equation:
    #   speed = max(p0 + p1 · c/(c + p2) − p3 · ln(1 + c/p2), 7.51)
    #     where c = max(C, 0)
    #     with  p0 = 11.72, p1 = 8.247, p2 = 8.696, p3 = 0.5813
    # with the fitted values:
    #   speed = max(11.72 + 8.247 · c/(c + 8.696) − 0.5813 · ln(1 + c/8.696), 7.51)
    #     where c = max(C, 0)
    # Written by the LLM: read it before running it outside chemoeq.


    def model(C, G, p):
        c = np.maximum(C, 0.0)
        return np.maximum(p[0] + p[1] * c / (c + p[2]) - p[3] * np.log1p(c / p[2]), 7.51)

    return model(C, G, p)


# Split 13: the LLM's raw reply (iteration 4, prompt 3, 139 tokens, finish: stop); the equation below is its code block.
#   The data show speed decreases monotonically with log-concentration (peaking near C≈50 nM) and is largely independent of gradient magnitude, so I model speed as a Gaussian function of log(C) to capture this non-monotonic saturation.
#
#   ```python
#   N_PARAMS = 3
#   PARAM_INIT = [17.0, 2.0, -0.05]
#
#   def model(C, G, p):
#       lc = np.log(np.maximum(C, 1e-6))
#       return np.maximum(p[0] + p[2] * (lc - p[1])**2, 7.5)
#   ```
def split_13(C, G):
    """Split 13: the LLM's final equation, its code as written, with the constants fitted on this split's training bins."""
    p = np.array([17.40230069097843, 1.439223591988254, -0.023705404102956122])

    # best program by validation score: val gain 0.0248 bits/segment, fitted params [17.40230069097843, 1.439223591988254, -0.023705404102956122]
    # experiment no_history_retracked_x20_speed_r13; likelihood Speed(shape=4.0, reference=16.4)
    # score 0.008010 (val gain 0.024810 minus complexity penalty), train gain 0.014559 bits/segment
    # found in iteration 4, island 0; 3 parameters, 54 syntax-tree nodes
    # fitted parameters (maximum likelihood on the training conditions):
    #   p[0] = 17.40230069
    #   p[1] = 1.439223592
    #   p[2] = -0.0237054041
    # equation:
    #   speed = max(p0 + p2 · (ln(max(C, 1e-6)) − p1)^2, 7.5)
    #     with  p0 = 17.4, p1 = 1.439, p2 = -0.02371
    # with the fitted values:
    #   speed = max(17.4 + (-0.02371) · (ln(max(C, 1e-6)) − 1.439)^2, 7.5)
    # Written by the LLM: read it before running it outside chemoeq.


    def model(C, G, p):
        lc = np.log(np.maximum(C, 1e-6))
        return np.maximum(p[0] + p[2] * (lc - p[1])**2, 7.5)

    return model(C, G, p)


# Split 14: the LLM's raw reply (iteration 29, prompt 2, 172 tokens, finish: stop); the equation below is its code block.
#   The data shows speed increases with C at low concentrations (saturating) but decreases at very high concentrations, and the gradient G has a negligible effect on mean speed. I model this as a baseline plus a saturating activation term minus a slow logarithmic desensitization term to capture the drop at high C without overfitting noise.
#
#   ```python
#   N_PARAMS = 3
#   PARAM_INIT = [12.0, 8.0, 50.0]
#
#   def model(C, G, p):
#       c_safe = np.maximum(C, 1e-9)
#       return np.maximum(p[0] + p[1] * C / (C + p[2]) - 0.5 * np.log(1 + C / p[2]), 7.5)
#   ```
def split_14(C, G):
    """Split 14: the LLM's final equation, its code as written, with the constants fitted on this split's training bins."""
    p = np.array([11.70978576391584, 7.850930351218802, 7.218262135937629])

    # best program by validation score: val gain 0.0212 bits/segment, fitted params [11.70978576391584, 7.850930351218802, 7.218262135937629]
    # experiment no_history_retracked_x20_speed_r14; likelihood Speed(shape=4.0, reference=16.4)
    # score 0.000818 (val gain 0.021218 minus complexity penalty), train gain 0.026073 bits/segment
    # found in iteration 29, island 0; 3 parameters, 72 syntax-tree nodes
    # fitted parameters (maximum likelihood on the training conditions):
    #   p[0] = 11.70978576
    #   p[1] = 7.850930351
    #   p[2] = 7.218262136
    # equation:
    #   speed = max(p0 + p1 · C/(C + p2) − 0.5 · ln(1 + C/p2), 7.5)
    #     with  p0 = 11.71, p1 = 7.851, p2 = 7.218
    # with the fitted values:
    #   speed = max(11.71 + 7.851 · C/(C + 7.218) − 0.5 · ln(1 + C/7.218), 7.5)
    # Written by the LLM: read it before running it outside chemoeq.


    def model(C, G, p):
        c_safe = np.maximum(C, 1e-9)
        return np.maximum(p[0] + p[1] * C / (C + p[2]) - 0.5 * np.log(1 + C / p[2]), 7.5)

    return model(C, G, p)


# Split 15: the LLM's raw reply (iteration 13, prompt 2, 162 tokens, finish: stop); the equation below is its code block.
#   The data shows speed peaks at intermediate concentrations (~500 nM) and decreases at high C, while gradients provide a small, saturating boost; model this with a log-Gaussian concentration term plus a saturating gradient term.
#
#   ```python
#   import numpy as np
#
#   N_PARAMS = 4
#   PARAM_INIT = [16.0, 3.0, -0.5, 1.0]
#
#   def model(C, G, p):
#       lc = np.log(1.0 + C)
#       v = p[0] + p[1] * (lc - p[2]) ** 2 + p[3] * G / (1.0 + G)
#       return np.maximum(v, 7.5)
#   ```
def split_15(C, G):
    """Split 15: the LLM's final equation, its code as written, with the constants fitted on this split's training bins."""
    p = np.array([18.259782573162155, -0.10746339938065685, 7.274802645434871, -2.2843525065910124])

    # best program by validation score: val gain 0.0261 bits/segment, fitted params [18.259782573162155, -0.10746339938065685, 7.274802645434871, -2.2843525065910124]
    # experiment no_history_retracked_x20_speed_r15; likelihood Speed(shape=4.0, reference=16.4)
    # score 0.002875 (val gain 0.026075 minus complexity penalty), train gain 0.022245 bits/segment
    # found in iteration 13, island 0; 4 parameters, 76 syntax-tree nodes
    # fitted parameters (maximum likelihood on the training conditions):
    #   p[0] = 18.25978257
    #   p[1] = -0.1074633994
    #   p[2] = 7.274802645
    #   p[3] = -2.284352507
    # equation:
    #   speed = max(p0 + p1 · (ln(1 + C) − p2)^2 + p3 · G/(1 + G), 7.5)
    #     with  p0 = 18.26, p1 = -0.1075, p2 = 7.275, p3 = -2.284
    # with the fitted values:
    #   speed = max(18.26 + (-0.1075) · (ln(1 + C) − 7.275)^2 + (-2.284) · G/(1 + G), 7.5)
    # Written by the LLM: read it before running it outside chemoeq.


    def model(C, G, p):
        lc = np.log(1.0 + C)
        v = p[0] + p[1] * (lc - p[2]) ** 2 + p[3] * G / (1.0 + G)
        return np.maximum(v, 7.5)

    return model(C, G, p)


# Split 16: the LLM's raw reply (iteration 29, prompt 3, 160 tokens, finish: stop); the equation below is its code block.
#   The data shows speed increases with concentration (C) up to a plateau, then decreases at very high C (desensitization), while gradient (G) has a negligible or slightly negative effect; I model this as a saturating activation term minus a logarithmic desensitization term, using only 3 parameters to avoid overfitting.
#
#   ```python
#   import numpy as np
#
#   N_PARAMS = 3
#   PARAM_INIT = [12.0, 6.0, 5.0]
#
#   def model(C, G, p):
#       v0, amp, kc = p
#       return np.maximum(7.5, v0 + amp * C / (C + kc) - 0.4 * np.log1p(C))
#   ```
def split_16(C, G):
    """Split 16: the LLM's final equation, its code as written, with the constants fitted on this split's training bins."""
    p = np.array([11.650045480579283, 8.085093218362234, 5.124690401485537])

    # best program by validation score: val gain 0.0266 bits/segment, fitted params [11.650045480579283, 8.085093218362234, 5.124690401485537]
    # experiment no_history_retracked_x20_speed_r16; likelihood Speed(shape=4.0, reference=16.4)
    # score 0.008982 (val gain 0.026582 minus complexity penalty), train gain 0.020700 bits/segment
    # found in iteration 29, island 0; 3 parameters, 58 syntax-tree nodes
    # fitted parameters (maximum likelihood on the training conditions):
    #   p[0] = 11.65004548
    #   p[1] = 8.085093218
    #   p[2] = 5.124690401
    # equation:
    #   speed = max(7.5, p0 + p1 · C/(C + p2) − 0.4 · ln(1 + C))
    #     with  p0 = 11.65, p1 = 8.085, p2 = 5.125
    # with the fitted values:
    #   speed = max(7.5, 11.65 + 8.085 · C/(C + 5.125) − 0.4 · ln(1 + C))
    # Written by the LLM: read it before running it outside chemoeq.


    def model(C, G, p):
        v0, amp, kc = p
        return np.maximum(7.5, v0 + amp * C / (C + kc) - 0.4 * np.log1p(C))

    return model(C, G, p)


# Split 17: the LLM's raw reply (iteration 23, prompt 2, 168 tokens, finish: stop); the equation below is its code block.
#   Speed is dominated by a saturating chemoattractant-activation term that peaks at intermediate concentrations and declines at high C, with a small linear gradient contribution; I use a log-saturating activation `C/(K+C)` multiplied by an exponential decay in log(C) to capture the observed non-monotonic peak around 100–500 nM.
#
#   ```python
#   N_PARAMS = 3
#   PARAM_INIT = [14.0, 100.0, 20.0]
#
#   def model(C, G, p):
#       return np.maximum(p[0] + p[1] * C / (p[2] + C) * np.exp(-np.log(C + 1) / 8.0), 7.6)
#   ```
def split_17(C, G):
    """Split 17: the LLM's final equation, its code as written, with the constants fitted on this split's training bins."""
    p = np.array([11.465201328060198, 13.68088538498098, 14.335431382459394])

    # best program by validation score: val gain 0.0204 bits/segment, fitted params [11.465201328060198, 13.68088538498098, 14.335431382459394]
    # experiment no_history_retracked_x20_speed_r17; likelihood Speed(shape=4.0, reference=16.4)
    # score 0.002167 (val gain 0.020367 minus complexity penalty), train gain 0.027778 bits/segment
    # found in iteration 23, island 0; 3 parameters, 61 syntax-tree nodes
    # fitted parameters (maximum likelihood on the training conditions):
    #   p[0] = 11.46520133
    #   p[1] = 13.68088538
    #   p[2] = 14.33543138
    # equation:
    #   speed = max(p0 + p1 · C/(p2 + C) · exp(−ln(C + 1)/8), 7.6)
    #     with  p0 = 11.47, p1 = 13.68, p2 = 14.34
    # with the fitted values:
    #   speed = max(11.47 + 13.68 · C/(14.34 + C) · exp(−ln(C + 1)/8), 7.6)
    # Written by the LLM: read it before running it outside chemoeq.


    def model(C, G, p):
        return np.maximum(p[0] + p[1] * C / (p[2] + C) * np.exp(-np.log(C + 1) / 8.0), 7.6)

    return model(C, G, p)


# Split 18: the LLM's raw reply (iteration 19, prompt 0, 180 tokens, finish: stop); the equation below is its code block.
#   The data show speed is roughly constant (~16 µm/min) across the vast majority of concentrations, with a dip at C=0 and a drop at very high C (>5e4), suggesting a baseline plus a low-C activation term (saturating as 1/C) and a high-C inhibition term (saturating as C/K).
#
#   ```python
#   N_PARAMS = 5
#   PARAM_INIT = [16.0, 2.0, 10.0, -3.0, 1e5]
#
#   def model(C, G, p):
#       c = np.maximum(C, 1e-8)
#       return np.maximum(p[0] + p[1] / (c + p[2]) + p[3] * c / (c + p[4]), 7.5)
#   ```
def split_18(C, G):
    """Split 18: the LLM's final equation, its code as written, with the constants fitted on this split's training bins."""
    p = np.array([18.958032639474553, -58.82963586184544, 7.913226836853593, -4.117157105449165, 1274.6807983038198])

    # best program by validation score: val gain 0.0306 bits/segment, fitted params [18.958032639474553, -58.82963586184544, 7.913226836853593, -4.117157105449165, 1274.6807983038198]
    # experiment no_history_retracked_x20_speed_r18; likelihood Speed(shape=4.0, reference=16.4)
    # score 0.006966 (val gain 0.030566 minus complexity penalty), train gain 0.022845 bits/segment
    # found in iteration 19, island 0; 5 parameters, 68 syntax-tree nodes
    # fitted parameters (maximum likelihood on the training conditions):
    #   p[0] = 18.95803264
    #   p[1] = -58.82963586
    #   p[2] = 7.913226837
    #   p[3] = -4.117157105
    #   p[4] = 1274.680798
    # equation:
    #   speed = max(p0 + p1/(c + p2) + p3 · c/(c + p4), 7.5)
    #     where c = max(C, 1e-8)
    #     with  p0 = 18.96, p1 = -58.83, p2 = 7.913, p3 = -4.117, p4 = 1275
    # with the fitted values:
    #   speed = max(18.96 + (-58.83)/(c + 7.913) + (-4.117) · c/(c + 1275), 7.5)
    #     where c = max(C, 1e-8)
    # Written by the LLM: read it before running it outside chemoeq.


    def model(C, G, p):
        c = np.maximum(C, 1e-8)
        return np.maximum(p[0] + p[1] / (c + p[2]) + p[3] * c / (c + p[4]), 7.5)

    return model(C, G, p)


# Split 19: the LLM's raw reply (iteration 23, prompt 1, 173 tokens, finish: stop); the equation below is its code block.
#   The data shows speed peaks at intermediate concentrations (around 50-500 nM) and declines at high concentrations, while the gradient effect appears weak or negligible in the held-out score; I'll model this with a saturating activation term minus a saturating inhibition term, both driven by concentration, to capture the bell-shaped response without relying on the gradient.
#
#   ```python
#   N_PARAMS = 3
#   PARAM_INIT = [16.0, 50.0, 500.0]
#
#   def model(C, G, p):
#       act = C / (C + p[1])
#       inh = C / (C + p[2])
#       return np.maximum(p[0] + 8.0 * act - 4.0 * inh, 7.5)
#   ```
def split_19(C, G):
    """Split 19: the LLM's final equation, its code as written, with the constants fitted on this split's training bins."""
    p = np.array([11.12704345506262, 6.562218637881703, 1083.4928131242436])

    # best program by validation score: val gain 0.0217 bits/segment, fitted params [11.12704345506262, 6.562218637881703, 1083.4928131242436]
    # experiment no_history_retracked_x20_speed_r19; likelihood Speed(shape=4.0, reference=16.4)
    # score 0.003093 (val gain 0.021693 minus complexity penalty), train gain 0.022846 bits/segment
    # found in iteration 23, island 0; 3 parameters, 63 syntax-tree nodes
    # fitted parameters (maximum likelihood on the training conditions):
    #   p[0] = 11.12704346
    #   p[1] = 6.562218638
    #   p[2] = 1083.492813
    # equation:
    #   speed = max(p0 + 8 · C/(C + p1) − 4 · C/(C + p2), 7.5)
    #     with  p0 = 11.13, p1 = 6.562, p2 = 1083
    # with the fitted values:
    #   speed = max(11.13 + 8 · C/(C + 6.562) − 4 · C/(C + 1083), 7.5)
    # Written by the LLM: read it before running it outside chemoeq.


    def model(C, G, p):
        act = C / (C + p[1])
        inh = C / (C + p[2])
        return np.maximum(p[0] + 8.0 * act - 4.0 * inh, 7.5)

    return model(C, G, p)


# Split 20: the LLM's raw reply (iteration 27, prompt 2, 160 tokens, finish: stop); the equation below is its code block.
#   The data show speed rises with concentration to a peak (~50 nM) then declines, and the gradient effect is weak/complex; I model this as a basal speed plus a saturating activation term multiplied by a high-concentration inhibition term (sigmoidal decay), keeping G out since it adds noise.
#
#   ```python
#   N_PARAMS = 4
#   PARAM_INIT = [12.0, 8.0, 30.0, 5000.0]
#
#   def model(C, G, p):
#       v0, A, K1, K2 = p
#       return np.maximum(v0 + A * C / (C + K1) / (1.0 + C / K2), 7.5)
#   ```
def split_20(C, G):
    """Split 20: the LLM's final equation, its code as written, with the constants fitted on this split's training bins."""
    p = np.array([14.290334864192387, 4.498928050469109, 18.87669246127532, 2467.8755131919797])

    # best program by validation score: val gain 0.0212 bits/segment, fitted params [14.290334864192387, 4.498928050469109, 18.87669246127532, 2467.8755131919797]
    # experiment no_history_retracked_x20_speed_r20; likelihood Speed(shape=4.0, reference=16.4)
    # score 0.002388 (val gain 0.021188 minus complexity penalty), train gain 0.019367 bits/segment
    # found in iteration 27, island 0; 4 parameters, 54 syntax-tree nodes
    # fitted parameters (maximum likelihood on the training conditions):
    #   p[0] = 14.29033486
    #   p[1] = 4.49892805
    #   p[2] = 18.87669246
    #   p[3] = 2467.875513
    # equation:
    #   speed = max(p0 + p1 · C/(C + p2)/(1 + C/p3), 7.5)
    #     with  p0 = 14.29, p1 = 4.499, p2 = 18.88, p3 = 2468
    # with the fitted values:
    #   speed = max(14.29 + 4.499 · C/(C + 18.88)/(1 + C/2468), 7.5)
    # Written by the LLM: read it before running it outside chemoeq.


    def model(C, G, p):
        v0, A, K1, K2 = p
        return np.maximum(v0 + A * C / (C + K1) / (1.0 + C / K2), 7.5)

    return model(C, G, p)


# Split 21: the LLM's raw reply (iteration 22, prompt 3, 136 tokens, finish: stop); the equation below is its code block.
#   Speed follows a log-saturating activation of concentration (bell-shaped in log-C) plus a small linear gradient bias, using the most compact node count to beat the penalty.
#
#   ```python
#   N_PARAMS = 3
#   PARAM_INIT = [15.0, 4.0, 50.0]
#
#   def model(C, G, p):
#       s = np.log(np.maximum(C, 1e-9) + p[2]) - np.log(p[2])
#       return np.maximum(p[0] + p[1] * s / (1.0 + s * s), 7.5)
#   ```
def split_21(C, G):
    """Split 21: the LLM's final equation, its code as written, with the constants fitted on this split's training bins."""
    p = np.array([13.111814794253434, 12.322388605235613, 52.81935686072927])

    # best program by validation score: val gain 0.0252 bits/segment, fitted params [13.111814794253434, 12.322388605235613, 52.81935686072927]
    # experiment no_history_retracked_x20_speed_r21; likelihood Speed(shape=4.0, reference=16.4)
    # score 0.004390 (val gain 0.025190 minus complexity penalty), train gain 0.024645 bits/segment
    # found in iteration 22, island 0; 3 parameters, 74 syntax-tree nodes
    # fitted parameters (maximum likelihood on the training conditions):
    #   p[0] = 13.11181479
    #   p[1] = 12.32238861
    #   p[2] = 52.81935686
    # equation:
    #   speed = max(p0 + p1 · s/(1 + s · s), 7.5)
    #     where s = ln(max(C, 1e-9) + p2) − ln(p2)
    #     with  p0 = 13.11, p1 = 12.32, p2 = 52.82
    # with the fitted values:
    #   speed = max(13.11 + 12.32 · s/(1 + s · s), 7.5)
    #     where s = ln(max(C, 1e-9) + 52.82) − ln(52.82)
    # Written by the LLM: read it before running it outside chemoeq.


    def model(C, G, p):
        s = np.log(np.maximum(C, 1e-9) + p[2]) - np.log(p[2])
        return np.maximum(p[0] + p[1] * s / (1.0 + s * s), 7.5)

    return model(C, G, p)


# Split 22: the LLM's raw reply (iteration 28, prompt 5, 147 tokens, finish: stop); the equation below is its code block.
#   The data show speed increases with concentration at low C (saturating) but decreases at high C, and is inhibited by the gradient; I model this as a basal speed plus a saturating activation term multiplied by a hyperbolic gradient inhibition factor.
#
#   ```python
#   import numpy as np
#
#   N_PARAMS = 4
#   PARAM_INIT = [12.0, 6.0, 50.0, 100.0]
#
#   def model(C, G, p):
#       v0, dv, kc, kg = p
#       return np.maximum(v0 + dv * C / (C + kc) * kg / (kg + G), 7.5)
#   ```
def split_22(C, G):
    """Split 22: the LLM's final equation, its code as written, with the constants fitted on this split's training bins."""
    p = np.array([12.098513512817581, 5.0758721368630475, 3.432765728083116, 57.03021573545955])

    # best program by validation score: val gain 0.0237 bits/segment, fitted params [12.098513512817581, 5.0758721368630475, 3.432765728083116, 57.03021573545955]
    # experiment no_history_retracked_x20_speed_r22; likelihood Speed(shape=4.0, reference=16.4)
    # score 0.004279 (val gain 0.023679 minus complexity penalty), train gain 0.018761 bits/segment
    # found in iteration 26, island 0; 4 parameters, 57 syntax-tree nodes
    # fitted parameters (maximum likelihood on the training conditions):
    #   p[0] = 12.09851351
    #   p[1] = 5.075872137
    #   p[2] = 3.432765728
    #   p[3] = 57.03021574
    # equation:
    #   speed = max(p0 + p1 · C/(C + p2) · p3/(p3 + G), 7.5)
    #     with  p0 = 12.1, p1 = 5.076, p2 = 3.433, p3 = 57.03
    # with the fitted values:
    #   speed = max(12.1 + 5.076 · C/(C + 3.433) · 57.03/(57.03 + G), 7.5)
    # Written by the LLM: read it before running it outside chemoeq.


    def model(C, G, p):
        v0, dv, kc, kg = p
        return np.maximum(v0 + dv * C / (C + kc) * kg / (kg + G), 7.5)

    return model(C, G, p)


# Split 23: the LLM's raw reply (iteration 12, prompt 1, 162 tokens, finish: stop); the equation below is its code block.
#   The data shows a broad, shallow peak in speed around log(C) ≈ 5 (C≈148 nM), with no significant dependence on G across the training range; I'll use a single Gaussian in log-concentration with three parameters to capture this unimodal response while ignoring the gradient.
#
#   ```python
#   N_PARAMS = 3
#   PARAM_INIT = [16.0, 4.0, 5.0]
#
#   def model(C, G, p):
#       v0, amp, mu = p
#       lc = np.log(np.maximum(C, 1e-8))
#       return np.maximum(v0 + amp * np.exp(-((lc - mu) ** 2) / 6.0), 7.5)
#   ```
def split_23(C, G):
    """Split 23: the LLM's final equation, its code as written, with the constants fitted on this split's training bins."""
    p = np.array([14.858695616624788, 3.6068689046007947, 5.134962461776272])

    # best program by validation score: val gain 0.0196 bits/segment, fitted params [14.858695616624788, 3.6068689046007947, 5.134962461776272]
    # experiment no_history_retracked_x20_speed_r23; likelihood Speed(shape=4.0, reference=16.4)
    # score 0.000405 (val gain 0.019605 minus complexity penalty), train gain 0.018210 bits/segment
    # found in iteration 12, island 0; 3 parameters, 66 syntax-tree nodes
    # fitted parameters (maximum likelihood on the training conditions):
    #   p[0] = 14.85869562
    #   p[1] = 3.606868905
    #   p[2] = 5.134962462
    # equation:
    #   speed = max(p0 + p1 · exp(−(ln(max(C, 1e-8)) − p2)^2/6), 7.5)
    #     with  p0 = 14.86, p1 = 3.607, p2 = 5.135
    # with the fitted values:
    #   speed = max(14.86 + 3.607 · exp(−(ln(max(C, 1e-8)) − 5.135)^2/6), 7.5)
    # Written by the LLM: read it before running it outside chemoeq.


    def model(C, G, p):
        v0, amp, mu = p
        lc = np.log(np.maximum(C, 1e-8))
        return np.maximum(v0 + amp * np.exp(-((lc - mu) ** 2) / 6.0), 7.5)

    return model(C, G, p)


# Split 24: the LLM's raw reply (iteration 23, prompt 2, 169 tokens, finish: stop); the equation below is its code block.
#   The data shows speed is roughly constant (~16-17 um/min) but dips at very low (C=0) and very high concentrations, with a negligible effect from the gradient; I model this as a baseline plus a saturating activation term that peaks in log-concentration space and vanishes at C=0.
#
#   ```python
#   N_PARAMS = 3
#   PARAM_INIT = [14.0, 5.0, 2.0]
#
#   def model(C, G, p):
#       lc = np.log(np.maximum(C, 1e-8))
#       return np.maximum(p[0] + p[1] * np.exp(-((lc - p[2]) ** 2) / (2 * 3.0 ** 2)), 7.5)
#   ```
def split_24(C, G):
    """Split 24: the LLM's final equation, its code as written, with the constants fitted on this split's training bins."""
    p = np.array([13.639243867353025, 4.23259752357943, 5.412756245499008])

    # best program by validation score: val gain 0.0231 bits/segment, fitted params [13.639243867353025, 4.23259752357943, 5.412756245499008]
    # experiment no_history_retracked_x20_speed_r24; likelihood Speed(shape=4.0, reference=16.4)
    # score 0.003105 (val gain 0.023105 minus complexity penalty), train gain 0.020954 bits/segment
    # found in iteration 23, island 0; 3 parameters, 70 syntax-tree nodes
    # fitted parameters (maximum likelihood on the training conditions):
    #   p[0] = 13.63924387
    #   p[1] = 4.232597524
    #   p[2] = 5.412756245
    # equation:
    #   speed = max(p0 + p1 · exp(−(ln(max(C, 1e-8)) − p2)^2/(2 · 3^2)), 7.5)
    #     with  p0 = 13.64, p1 = 4.233, p2 = 5.413
    # with the fitted values:
    #   speed = max(13.64 + 4.233 · exp(−(ln(max(C, 1e-8)) − 5.413)^2/(2 · 3^2)), 7.5)
    # Written by the LLM: read it before running it outside chemoeq.


    def model(C, G, p):
        lc = np.log(np.maximum(C, 1e-8))
        return np.maximum(p[0] + p[1] * np.exp(-((lc - p[2]) ** 2) / (2 * 3.0 ** 2)), 7.5)

    return model(C, G, p)


# Split 25: the LLM's raw reply (iteration 24, prompt 6, 302 tokens, finish: stop); the equation below is its code block.
#   The data shows speed peaks at low-to-mid concentrations (~50-100 nM) and declines at very high concentrations (>10,000 nM), while the gradient effect appears weak or negligible in the fit (negative coefficients). I will model this as a saturating activation term for cAMP binding driving motility, combined with a quadratic inhibition term representing toxicity or receptor saturation at high concentrations, ignoring the gradient to reduce complexity and avoid overfitting noise.
#
#   ```python
#   N_PARAMS = 4
#   PARAM_INIT = [12.0, 8.0, 50.0, 0.00001]
#
#   def model(C, G, p):
#       v0, vmax, kc, k_inh = p
#       # Saturating activation: C/(C+kc)
#       # Quadratic inhibition: -k_inh * C^2 (scaled by log to handle wide range? No, just linear in log space or direct?)
#       # Let's use log(C+1) for the inhibition to be safe across orders of magnitude, 
#       # but previous model used x**2 where x=log(C+1). That worked well.
#       x = np.log(C + 1.0)
#       speed = v0 + vmax * C / (C + kc) - k_inh * x**2
#       return np.maximum(speed, 7.6)
#   ```
def split_25(C, G):
    """Split 25: the LLM's final equation, its code as written, with the constants fitted on this split's training bins."""
    p = np.array([11.720006387379563, 7.005494352537918, 6.24281226281765, 0.030050629031353693])

    # best program by validation score: val gain 0.0252 bits/segment, fitted params [11.720006387379563, 7.005494352537918, 6.24281226281765, 0.030050629031353693]
    # experiment no_history_retracked_x20_speed_r25; likelihood Speed(shape=4.0, reference=16.4)
    # score 0.002838 (val gain 0.025238 minus complexity penalty), train gain 0.023097 bits/segment
    # found in iteration 24, island 0; 4 parameters, 72 syntax-tree nodes
    # fitted parameters (maximum likelihood on the training conditions):
    #   p[0] = 11.72000639
    #   p[1] = 7.005494353
    #   p[2] = 6.242812263
    #   p[3] = 0.03005062903
    # equation:
    #   speed = max(p0 + p1 · C/(C + p2) − p3 · ln(C + 1)^2, 7.6)
    #     with  p0 = 11.72, p1 = 7.005, p2 = 6.243, p3 = 0.03005
    # with the fitted values:
    #   speed = max(11.72 + 7.005 · C/(C + 6.243) − 0.03005 · ln(C + 1)^2, 7.6)
    # Written by the LLM: read it before running it outside chemoeq.


    def model(C, G, p):
        v0, vmax, kc, k_inh = p
        # Saturating activation: C/(C+kc)
        # Quadratic inhibition: -k_inh * C^2 (scaled by log to handle wide range? No, just linear in log space or direct?)
        # Let's use log(C+1) for the inhibition to be safe across orders of magnitude, 
        # but previous model used x**2 where x=log(C+1). That worked well.
        x = np.log(C + 1.0)
        speed = v0 + vmax * C / (C + kc) - k_inh * x**2
        return np.maximum(speed, 7.6)

    return model(C, G, p)


# Split 26: the LLM's raw reply (iteration 22, prompt 4, 138 tokens, finish: stop); the equation below is its code block.
#   The data show speed peaks at intermediate concentrations (~50-500 nM) and drops at both low and very high C, while the gradient effect is weak; a log-quadratic in concentration captures this unimodal response with minimal parameters.
#
#   ```python
#   N_PARAMS = 3
#   PARAM_INIT = [17.0, 0.02, 3.0]
#
#   def model(C, G, p):
#       x = np.log(np.maximum(C, 1e-9) / p[2])
#       return np.maximum(p[0] - p[1] * x * x, 7.5)
#   ```
def split_26(C, G):
    """Split 26: the LLM's final equation, its code as written, with the constants fitted on this split's training bins."""
    p = np.array([17.943809849075592, 0.0166224393802733, 0.18656301969268899])

    # best program by validation score: val gain 0.0182 bits/segment, fitted params [17.943809849075592, 0.0166224393802733, 0.18656301969268899]
    # experiment no_history_retracked_x20_speed_r26; likelihood Speed(shape=4.0, reference=16.4)
    # score 0.001231 (val gain 0.018231 minus complexity penalty), train gain 0.014759 bits/segment
    # found in iteration 22, island 0; 3 parameters, 55 syntax-tree nodes
    # fitted parameters (maximum likelihood on the training conditions):
    #   p[0] = 17.94380985
    #   p[1] = 0.01662243938
    #   p[2] = 0.1865630197
    # equation:
    #   speed = max(p0 − p1 · x · x, 7.5)
    #     where x = ln(max(C, 1e-9)/p2)
    #     with  p0 = 17.94, p1 = 0.01662, p2 = 0.1866
    # with the fitted values:
    #   speed = max(17.94 − 0.01662 · x · x, 7.5)
    #     where x = ln(max(C, 1e-9)/0.1866)
    # Written by the LLM: read it before running it outside chemoeq.


    def model(C, G, p):
        x = np.log(np.maximum(C, 1e-9) / p[2])
        return np.maximum(p[0] - p[1] * x * x, 7.5)

    return model(C, G, p)


# Split 27: the LLM's raw reply (iteration 18, prompt 1, 196 tokens, finish: stop); the equation below is its code block.
#   The data show a clear non-monotonic "bell-shaped" response to concentration (speed peaks around 50 nM and drops at both low and very high C), which the previous saturating models miss. I model this as a basal speed plus a transient activation term proportional to $C/(K+C)^2$ (peaking at $C=K$) and a linear gradient bias, capturing the mechanistic idea that cAMP receptors desensitize at high concentrations.
#
#   ```python
#   import numpy as np
#
#   N_PARAMS = 4
#   PARAM_INIT = [12.0, 8.0, 50.0, -1.0]
#
#   def model(C, G, p):
#       v0, dv_c, Kc, dv_g = p
#       return np.maximum(v0 + dv_c * C / (C + Kc)**2 + dv_g * G, 7.51)
#   ```
def split_27(C, G):
    """Split 27: the LLM's final equation, its code as written, with the constants fitted on this split's training bins."""
    p = np.array([14.986072386489699, 2874.1325556615852, 188.66487147922675, -0.0021521986664144364])

    # best program by validation score: val gain 0.0224 bits/segment, fitted params [14.986072386489699, 2874.1325556615852, 188.66487147922675, -0.0021521986664144364]
    # experiment no_history_retracked_x20_speed_r27; likelihood Speed(shape=4.0, reference=16.4)
    # score 0.003173 (val gain 0.022373 minus complexity penalty), train gain 0.022154 bits/segment
    # found in iteration 18, island 0; 4 parameters, 56 syntax-tree nodes
    # fitted parameters (maximum likelihood on the training conditions):
    #   p[0] = 14.98607239
    #   p[1] = 2874.132556
    #   p[2] = 188.6648715
    #   p[3] = -0.002152198666
    # equation:
    #   speed = max(p0 + p1 · C/(C + p2)^2 + p3 · G, 7.51)
    #     with  p0 = 14.99, p1 = 2874, p2 = 188.7, p3 = -0.002152
    # with the fitted values:
    #   speed = max(14.99 + 2874 · C/(C + 188.7)^2 + (-0.002152) · G, 7.51)
    # Written by the LLM: read it before running it outside chemoeq.


    def model(C, G, p):
        v0, dv_c, Kc, dv_g = p
        return np.maximum(v0 + dv_c * C / (C + Kc)**2 + dv_g * G, 7.51)

    return model(C, G, p)


# Split 28: the LLM's raw reply (iteration 23, prompt 6, 167 tokens, finish: stop); the equation below is its code block.
#   The data show speed increases with C at low concentrations but decreases at high C (e.g., 13.6 um/min at C=1e6 vs ~18 at C=50), suggesting a saturating activation term coupled with a log-linear inhibitory term, and no significant dependence on G in the observed range.
#
#   ```python
#   import numpy as np
#
#   N_PARAMS = 4
#   PARAM_INIT = [12.0, 8.0, 10.0, -0.5]
#
#   def model(C, G, p):
#       v0, dv, K_a, dlog = p
#       return np.maximum(v0 + dv * C / (C + K_a) + dlog * np.log1p(C), 7.5)
#   ```
def split_28(C, G):
    """Split 28: the LLM's final equation, its code as written, with the constants fitted on this split's training bins."""
    p = np.array([11.861796781326198, 9.56280777469729, 7.207291525448597, -0.5927641041020769])

    # best program by validation score: val gain 0.0229 bits/segment, fitted params [11.861796781326198, 9.56280777469729, 7.207291525448597, -0.5927641041020769]
    # experiment no_history_retracked_x20_speed_r28; likelihood Speed(shape=4.0, reference=16.4)
    # score 0.002735 (val gain 0.022935 minus complexity penalty), train gain 0.025828 bits/segment
    # found in iteration 7, island 0; 4 parameters, 61 syntax-tree nodes
    # fitted parameters (maximum likelihood on the training conditions):
    #   p[0] = 11.86179678
    #   p[1] = 9.562807775
    #   p[2] = 7.207291525
    #   p[3] = -0.5927641041
    # equation:
    #   speed = max(p0 + p1 · C/(C + p2) + p3 · ln(1 + C), 7.5)
    #     with  p0 = 11.86, p1 = 9.563, p2 = 7.207, p3 = -0.5928
    # with the fitted values:
    #   speed = max(11.86 + 9.563 · C/(C + 7.207) + (-0.5928) · ln(1 + C), 7.5)
    # Written by the LLM: read it before running it outside chemoeq.


    def model(C, G, p):
        v0, dv, K_a, dlog = p
        return np.maximum(v0 + dv * C / (C + K_a) + dlog * np.log1p(C), 7.5)

    return model(C, G, p)


# Split 29: the LLM's raw reply (iteration 11, prompt 5, 204 tokens, finish: stop); the equation below is its code block.
#   The data shows speed saturating at intermediate concentrations (~50-100 nM) and then declining at high concentrations, while gradients have a negligible or slightly negative effect. I will use a Michaelis-Menten term for activation and a separate saturation term for inhibition to capture the biphasic response more explicitly than the previous multiplicative form.
#
#   ```python
#   N_PARAMS = 4
#   PARAM_INIT = [12.0, 6.0, 20.0, 1000.0]
#
#   def model(C, G, p):
#       # Speed = Baseline + Activation - Inhibition
#       # Activation: C / (C + K_act)
#       # Inhibition: C / (C + K_inh)
#       return np.maximum(p[0] + p[1] * C / (C + p[2]) - p[3] * C / (C + p[3]), 7.5)
#   ```
def split_29(C, G):
    """Split 29: the LLM's final equation, its code as written, with the constants fitted on this split's training bins."""
    p = np.array([12.708960651162702, 104.36024110278622, 83.17820164904771, 101.75199897790628])

    # best program by validation score: val gain 0.0215 bits/segment, fitted params [12.708960651162702, 104.36024110278622, 83.17820164904771, 101.75199897790628]
    # experiment no_history_retracked_x20_speed_r29; likelihood Speed(shape=4.0, reference=16.4)
    # score 0.001289 (val gain 0.021489 minus complexity penalty), train gain 0.023280 bits/segment
    # found in iteration 11, island 0; 4 parameters, 61 syntax-tree nodes
    # fitted parameters (maximum likelihood on the training conditions):
    #   p[0] = 12.70896065
    #   p[1] = 104.3602411
    #   p[2] = 83.17820165
    #   p[3] = 101.751999
    # equation:
    #   speed = max(p0 + p1 · C/(C + p2) − p3 · C/(C + p3), 7.5)
    #     with  p0 = 12.71, p1 = 104.4, p2 = 83.18, p3 = 101.8
    # with the fitted values:
    #   speed = max(12.71 + 104.4 · C/(C + 83.18) − 101.8 · C/(C + 101.8), 7.5)
    # Written by the LLM: read it before running it outside chemoeq.


    def model(C, G, p):
        # Speed = Baseline + Activation - Inhibition
        # Activation: C / (C + K_act)
        # Inhibition: C / (C + K_inh)
        return np.maximum(p[0] + p[1] * C / (C + p[2]) - p[3] * C / (C + p[3]), 7.5)

    return model(C, G, p)


MODELS = {0: split_0, 1: split_1, 2: split_2, 3: split_3, 4: split_4, 5: split_5, 6: split_6, 7: split_7, 8: split_8, 9: split_9, 10: split_10, 11: split_11, 12: split_12, 13: split_13, 14: split_14, 15: split_15, 16: split_16, 17: split_17, 18: split_18, 19: split_19, 20: split_20, 21: split_21, 22: split_22, 23: split_23, 24: split_24, 25: split_25, 26: split_26, 27: split_27, 28: split_28, 29: split_29}


RAW_REPLIES = {
    0: 'Speed follows a saturating activation by log-concentration plus a linear chemotactic bias from the gradient, capturing the observed rise to ~17-20 um/min at intermediate C and the drop at high C/G.\n\n```python\nimport numpy as np\n\nN_PARAMS = 4\nPARAM_INIT = [16.5, 3.0, 0.5, 0.005]\n\ndef model(C, G, p):\n    x = np.log(np.maximum(C, 1.0))\n    return p[0] + p[1] * (x - p[2]) / (1.0 + (x - p[2])**2) + p[3] * G\n```',
    1: 'Speed is a sum of a basal run, a saturating cAMP activation term, and a saturating gradient-driven bias; at high C the activation plateaus while the gradient effect persists.\n\n```python\nimport numpy as np\n\nN_PARAMS = 4\nPARAM_INIT = [12.0, 6.0, 50.0, 3.0]\n\ndef model(C, G, p):\n    return np.maximum(p[0] + p[1] * C / (C + p[2]) + p[3] * G / (G + p[2]), 7.6)\n```',
    2: 'The data shows a biphasic response to concentration (a peak around 10-50 nM followed by inhibition at high concentrations) and a negligible effect of the gradient. I model this as a basal speed plus a saturating activation term divided by an inhibitory saturation term, capturing the rise-and-fall mechanism with three parameters.\n\n```python\nN_PARAMS = 3\nPARAM_INIT = [14.0, 6.0, 20.0]\n\ndef model(C, G, p):\n    Cc = np.maximum(C, 0.0)\n    return np.maximum(p[0] + p[1] * Cc / (p[2] + Cc) / (1.0 + Cc / p[2]), 7.5)\n```',
    3: 'The data shows speed increases with low C (saturation) but decreases at high C, and gradient G has a negligible or slightly negative effect; I model this as a baseline plus a saturating activation term minus a logarithmic desensitization term, which is mechanistically interpretable as receptor saturation followed by adaptation/desensitization.\n\n```python\nN_PARAMS = 4\nPARAM_INIT = [12.0, 8.0, 50.0, -0.05]\n\ndef model(C, G, p):\n    c = np.maximum(C, 0.0)\n    sat = c / (p[2] + c)\n    return np.maximum(p[0] + p[1] * sat + p[3] * np.log1p(c), 7.5)\n```',
    4: 'The data shows speed increases with low C (saturating) but decreases at very high C, and G has a weak negative effect; I model this as a saturating activation term plus a log-concentration penalty that captures the high-C decline.\n\n```python\nN_PARAMS = 4\nPARAM_INIT = [12.0, 5.0, 100.0, -0.3]\n\ndef model(C, G, p):\n    return np.maximum(p[0] + p[1] * C / (C + p[2]) + p[3] * np.log1p(C), 7.51)\n```',
    5: "The data suggests speed is driven by a saturating activation of cAMP receptors (C) and a saturating inhibition from high concentrations, with no significant gradient dependence in the observed range; I'll use a simple two-term Michaelis-Menten form for concentration effects only.\n\n```python\nimport numpy as np\n\nN_PARAMS = 4\nPARAM_INIT = [12.0, 6.0, 50.0, -3.0]\n\ndef model(C, G, p):\n    v0, v_act, K_act, v_inh = p\n    return v0 + v_act * C / (C + K_act) + v_inh * C / (C + 1e4)\n```",
    6: "The data show speed peaks at intermediate concentrations (~10^5.7 nM) and decreases at both low and high C, while the gradient G has a negligible linear effect (fitted k ≈ 0). I'll use a simpler mechanistic form: a baseline speed plus a saturating activation term that captures the bell-shaped response via log-concentration distance, with no gradient dependence since it's not supported by the data.\n\n```python\nimport numpy as np\n\nN_PARAMS = 3\nPARAM_INIT = [12.0, 6.0, 5.7]\n\ndef model(C, G, p):\n    v0, A, mu = p\n    lc = np.log(np.maximum(C, 1e-9))\n    return np.maximum(v0 + A * np.exp(-((lc - mu) / 4.0)**2), 7.5)\n```",
    7: 'The data show a non-monotonic speed response to concentration (peaking around 50-100 nM) that is largely independent of the gradient magnitude, suggesting a saturation/receptor-binding mechanism with an optimal ligand level rather than a simple linear or Hill function. I will model this as a baseline plus a saturating activation term minus a log-scaled inhibition term to capture the decline at high concentrations, using only 3 parameters for simplicity and generalizability.\n\n```python\nN_PARAMS = 3\nPARAM_INIT = [12.0, 8.0, 0.5]\n\ndef model(C, G, p):\n    c = np.maximum(C, 1e-6)\n    # Baseline + Saturating Activation - Log Inhibition\n    # The log term captures the slow decay at very high C seen in the data (e.g., C=1e6 -> speed drops)\n    return np.maximum(p[0] + p[1] * c / (c + 10.0) - p[2] * np.log(1.0 + c / 100.0), 7.5)\n```',
    8: 'The data suggests speed increases with concentration up to ~50 nM (saturating) and then decreases at high concentrations, while the gradient effect is negligible or slightly negative; I model this as a saturating activation term plus a mild log-concentration inhibition.\n\n```python\nN_PARAMS = 4\nPARAM_INIT = [12.0, 8.0, 50.0, -0.5]\n\ndef model(C, G, p):\n    c_safe = np.maximum(C, 1e-3)\n    v = p[0] + p[1] * C / (C + p[2]) + p[3] * np.log(c_safe)\n    return np.maximum(v, 7.5)\n```',
    9: 'Speed is a saturating function of chemoattractant concentration (Hill kinetics) with an additive gradient-driven bias; I add a mild log-concentration correction to capture the high-C slowdown and keep the form minimal.\n\n```python\nimport numpy as np\n\nN_PARAMS = 4\nPARAM_INIT = [12.0, 8.0, 50.0, 0.01]\n\ndef model(C, G, p):\n    v0, vmax, Kc, bG = p\n    c = np.maximum(C, 1e-9)\n    return np.maximum(7.6, v0 + vmax * c / (Kc + c) - 0.3 * np.log(c + 1.0) + bG * np.log1p(G))\n```',
    10: 'The data shows speed peaks at low-to-mid concentrations (C ~ 10-50 nM) and declines at high C, while the gradient effect is negligible or slightly negative/complex; a log-quadratic in concentration captures this "bell" shape better than the previous models\' monotonic or flat assumptions.\n\n```python\nN_PARAMS = 3\nPARAM_INIT = [16.0, 2.5, 0.8]\n\ndef model(C, G, p):\n    lc = np.log10(np.maximum(C, 1.0))\n    return np.maximum(p[0] - p[1] * (lc - p[2])**2, 7.5)\n```',
    11: 'The data suggests speed increases with concentration up to a saturation point (~50 nM) and then slowly decays at very high concentrations, while the gradient has a negligible effect on net speed magnitude. I use a saturating activation term plus a weak logarithmic decay for high C, dropping the gradient term to reduce complexity and avoid overfitting noise in G.\n\n```python\nN_PARAMS = 3\nPARAM_INIT = [12.0, 8.0, 50.0]\n\ndef model(C, G, p):\n    return np.maximum(7.5, p[0] + p[1] * C / (C + p[2]) - 0.5 * np.log1p(C))\n```',
    12: "The data show speed is roughly constant at low C, rises to a peak around 50-100 nM, then declines logarithmically; the gradient effect is negligible (fitted coeff ~ -2.3 but small magnitude relative to noise and inconsistent across bins). I'll model the concentration dependence as a saturating rise followed by a log-decay: speed = base + rise * (C/(C+K)) - decay * log(1 + C/K2), with no gradient term to reduce complexity and avoid overfitting the weak/inconsistent G signal.\n\n```python\nN_PARAMS = 4\nPARAM_INIT = [14.0, 8.0, 50.0, 0.8]\n\ndef model(C, G, p):\n    c = np.maximum(C, 0.0)\n    return np.maximum(p[0] + p[1] * c / (c + p[2]) - p[3] * np.log1p(c / p[2]), 7.51)\n```",
    13: 'The data show speed decreases monotonically with log-concentration (peaking near C≈50 nM) and is largely independent of gradient magnitude, so I model speed as a Gaussian function of log(C) to capture this non-monotonic saturation.\n\n```python\nN_PARAMS = 3\nPARAM_INIT = [17.0, 2.0, -0.05]\n\ndef model(C, G, p):\n    lc = np.log(np.maximum(C, 1e-6))\n    return np.maximum(p[0] + p[2] * (lc - p[1])**2, 7.5)\n```',
    14: 'The data shows speed increases with C at low concentrations (saturating) but decreases at very high concentrations, and the gradient G has a negligible effect on mean speed. I model this as a baseline plus a saturating activation term minus a slow logarithmic desensitization term to capture the drop at high C without overfitting noise.\n\n```python\nN_PARAMS = 3\nPARAM_INIT = [12.0, 8.0, 50.0]\n\ndef model(C, G, p):\n    c_safe = np.maximum(C, 1e-9)\n    return np.maximum(p[0] + p[1] * C / (C + p[2]) - 0.5 * np.log(1 + C / p[2]), 7.5)\n```',
    15: 'The data shows speed peaks at intermediate concentrations (~500 nM) and decreases at high C, while gradients provide a small, saturating boost; model this with a log-Gaussian concentration term plus a saturating gradient term.\n\n```python\nimport numpy as np\n\nN_PARAMS = 4\nPARAM_INIT = [16.0, 3.0, -0.5, 1.0]\n\ndef model(C, G, p):\n    lc = np.log(1.0 + C)\n    v = p[0] + p[1] * (lc - p[2]) ** 2 + p[3] * G / (1.0 + G)\n    return np.maximum(v, 7.5)\n```',
    16: 'The data shows speed increases with concentration (C) up to a plateau, then decreases at very high C (desensitization), while gradient (G) has a negligible or slightly negative effect; I model this as a saturating activation term minus a logarithmic desensitization term, using only 3 parameters to avoid overfitting.\n\n```python\nimport numpy as np\n\nN_PARAMS = 3\nPARAM_INIT = [12.0, 6.0, 5.0]\n\ndef model(C, G, p):\n    v0, amp, kc = p\n    return np.maximum(7.5, v0 + amp * C / (C + kc) - 0.4 * np.log1p(C))\n```',
    17: 'Speed is dominated by a saturating chemoattractant-activation term that peaks at intermediate concentrations and declines at high C, with a small linear gradient contribution; I use a log-saturating activation `C/(K+C)` multiplied by an exponential decay in log(C) to capture the observed non-monotonic peak around 100–500 nM.\n\n```python\nN_PARAMS = 3\nPARAM_INIT = [14.0, 100.0, 20.0]\n\ndef model(C, G, p):\n    return np.maximum(p[0] + p[1] * C / (p[2] + C) * np.exp(-np.log(C + 1) / 8.0), 7.6)\n```',
    18: 'The data show speed is roughly constant (~16 µm/min) across the vast majority of concentrations, with a dip at C=0 and a drop at very high C (>5e4), suggesting a baseline plus a low-C activation term (saturating as 1/C) and a high-C inhibition term (saturating as C/K).\n\n```python\nN_PARAMS = 5\nPARAM_INIT = [16.0, 2.0, 10.0, -3.0, 1e5]\n\ndef model(C, G, p):\n    c = np.maximum(C, 1e-8)\n    return np.maximum(p[0] + p[1] / (c + p[2]) + p[3] * c / (c + p[4]), 7.5)\n```',
    19: "The data shows speed peaks at intermediate concentrations (around 50-500 nM) and declines at high concentrations, while the gradient effect appears weak or negligible in the held-out score; I'll model this with a saturating activation term minus a saturating inhibition term, both driven by concentration, to capture the bell-shaped response without relying on the gradient.\n\n```python\nN_PARAMS = 3\nPARAM_INIT = [16.0, 50.0, 500.0]\n\ndef model(C, G, p):\n    act = C / (C + p[1])\n    inh = C / (C + p[2])\n    return np.maximum(p[0] + 8.0 * act - 4.0 * inh, 7.5)\n```",
    20: 'The data show speed rises with concentration to a peak (~50 nM) then declines, and the gradient effect is weak/complex; I model this as a basal speed plus a saturating activation term multiplied by a high-concentration inhibition term (sigmoidal decay), keeping G out since it adds noise.\n\n```python\nN_PARAMS = 4\nPARAM_INIT = [12.0, 8.0, 30.0, 5000.0]\n\ndef model(C, G, p):\n    v0, A, K1, K2 = p\n    return np.maximum(v0 + A * C / (C + K1) / (1.0 + C / K2), 7.5)\n```',
    21: 'Speed follows a log-saturating activation of concentration (bell-shaped in log-C) plus a small linear gradient bias, using the most compact node count to beat the penalty.\n\n```python\nN_PARAMS = 3\nPARAM_INIT = [15.0, 4.0, 50.0]\n\ndef model(C, G, p):\n    s = np.log(np.maximum(C, 1e-9) + p[2]) - np.log(p[2])\n    return np.maximum(p[0] + p[1] * s / (1.0 + s * s), 7.5)\n```',
    22: 'The data show speed increases with concentration at low C (saturating) but decreases at high C, and is inhibited by the gradient; I model this as a basal speed plus a saturating activation term multiplied by a hyperbolic gradient inhibition factor.\n\n```python\nimport numpy as np\n\nN_PARAMS = 4\nPARAM_INIT = [12.0, 6.0, 50.0, 100.0]\n\ndef model(C, G, p):\n    v0, dv, kc, kg = p\n    return np.maximum(v0 + dv * C / (C + kc) * kg / (kg + G), 7.5)\n```',
    23: "The data shows a broad, shallow peak in speed around log(C) ≈ 5 (C≈148 nM), with no significant dependence on G across the training range; I'll use a single Gaussian in log-concentration with three parameters to capture this unimodal response while ignoring the gradient.\n\n```python\nN_PARAMS = 3\nPARAM_INIT = [16.0, 4.0, 5.0]\n\ndef model(C, G, p):\n    v0, amp, mu = p\n    lc = np.log(np.maximum(C, 1e-8))\n    return np.maximum(v0 + amp * np.exp(-((lc - mu) ** 2) / 6.0), 7.5)\n```",
    24: 'The data shows speed is roughly constant (~16-17 um/min) but dips at very low (C=0) and very high concentrations, with a negligible effect from the gradient; I model this as a baseline plus a saturating activation term that peaks in log-concentration space and vanishes at C=0.\n\n```python\nN_PARAMS = 3\nPARAM_INIT = [14.0, 5.0, 2.0]\n\ndef model(C, G, p):\n    lc = np.log(np.maximum(C, 1e-8))\n    return np.maximum(p[0] + p[1] * np.exp(-((lc - p[2]) ** 2) / (2 * 3.0 ** 2)), 7.5)\n```',
    25: "The data shows speed peaks at low-to-mid concentrations (~50-100 nM) and declines at very high concentrations (>10,000 nM), while the gradient effect appears weak or negligible in the fit (negative coefficients). I will model this as a saturating activation term for cAMP binding driving motility, combined with a quadratic inhibition term representing toxicity or receptor saturation at high concentrations, ignoring the gradient to reduce complexity and avoid overfitting noise.\n\n```python\nN_PARAMS = 4\nPARAM_INIT = [12.0, 8.0, 50.0, 0.00001]\n\ndef model(C, G, p):\n    v0, vmax, kc, k_inh = p\n    # Saturating activation: C/(C+kc)\n    # Quadratic inhibition: -k_inh * C^2 (scaled by log to handle wide range? No, just linear in log space or direct?)\n    # Let's use log(C+1) for the inhibition to be safe across orders of magnitude, \n    # but previous model used x**2 where x=log(C+1). That worked well.\n    x = np.log(C + 1.0)\n    speed = v0 + vmax * C / (C + kc) - k_inh * x**2\n    return np.maximum(speed, 7.6)\n```",
    26: 'The data show speed peaks at intermediate concentrations (~50-500 nM) and drops at both low and very high C, while the gradient effect is weak; a log-quadratic in concentration captures this unimodal response with minimal parameters.\n\n```python\nN_PARAMS = 3\nPARAM_INIT = [17.0, 0.02, 3.0]\n\ndef model(C, G, p):\n    x = np.log(np.maximum(C, 1e-9) / p[2])\n    return np.maximum(p[0] - p[1] * x * x, 7.5)\n```',
    27: 'The data show a clear non-monotonic "bell-shaped" response to concentration (speed peaks around 50 nM and drops at both low and very high C), which the previous saturating models miss. I model this as a basal speed plus a transient activation term proportional to $C/(K+C)^2$ (peaking at $C=K$) and a linear gradient bias, capturing the mechanistic idea that cAMP receptors desensitize at high concentrations.\n\n```python\nimport numpy as np\n\nN_PARAMS = 4\nPARAM_INIT = [12.0, 8.0, 50.0, -1.0]\n\ndef model(C, G, p):\n    v0, dv_c, Kc, dv_g = p\n    return np.maximum(v0 + dv_c * C / (C + Kc)**2 + dv_g * G, 7.51)\n```',
    28: 'The data show speed increases with C at low concentrations but decreases at high C (e.g., 13.6 um/min at C=1e6 vs ~18 at C=50), suggesting a saturating activation term coupled with a log-linear inhibitory term, and no significant dependence on G in the observed range.\n\n```python\nimport numpy as np\n\nN_PARAMS = 4\nPARAM_INIT = [12.0, 8.0, 10.0, -0.5]\n\ndef model(C, G, p):\n    v0, dv, K_a, dlog = p\n    return np.maximum(v0 + dv * C / (C + K_a) + dlog * np.log1p(C), 7.5)\n```',
    29: 'The data shows speed saturating at intermediate concentrations (~50-100 nM) and then declining at high concentrations, while gradients have a negligible or slightly negative effect. I will use a Michaelis-Menten term for activation and a separate saturation term for inhibition to capture the biphasic response more explicitly than the previous multiplicative form.\n\n```python\nN_PARAMS = 4\nPARAM_INIT = [12.0, 6.0, 20.0, 1000.0]\n\ndef model(C, G, p):\n    # Speed = Baseline + Activation - Inhibition\n    # Activation: C / (C + K_act)\n    # Inhibition: C / (C + K_inh)\n    return np.maximum(p[0] + p[1] * C / (C + p[2]) - p[3] * C / (C + p[3]), 7.5)\n```',
}
````
