## Supplemental file 1 for "Understanding chemotaxis through AI-guided equation discovery from quantitative experimental data": S25_pysr_speed_complexity_penalty_x0_01.py

```
"""S25 Table as Python: PySR equations for speed, complexity penalty ×0.01.

split_<r>(C, G) gives the predicted speed (µm/min) of split r (30 splits: 0-29); C is the concentration in nM, G the
gradient in nM/um, both NumPy arrays (or numbers). Each function holds the program exactly as it was written,
called with its fitted constants p.
"""
import math

import numpy as np


def split_0(C, G):
    """Split 0: the PySR's final equation, its code as written, with the constants fitted on this split's training bins."""
    p = np.array([-1.253900467181902, 0.8731685807319626, 1.253900467181902, 1.8638217966602366, 2.2094421978118692, 22.318702267152307, 26.90248760880863, 31.73821963675865, 624.8030140865044])

    # PySR retracked30_speed_x0_01 on split 0 (rows in /home/dver/Documents/chemoeqmaster/chemoeqprimitive/data_retracked30, bins weighted equal): best hall-of-fame program by val score
    # score 0.026123 (val gain 0.026147 minus penalty), train gain 0.028578 bits/bin
    # 9 parameters, 152 syntax-tree nodes (chemoeq count)
    # equation (constants fitted on train): speed = 1.253900467181902*log(C + 2.209442197811869) - 1.253900467181902*log(C + 31.73821963675865) - 1.253900467181902*log(0.8731685807319626*C + 624.8030140865044*G + 26.902487608808632) - 1.253900467181902*log(C - G + 31.73821963675865) + 1.863821796660237*log(C + G + 2.209442197811869) + 22.318702267152309


    def model(C, G, p):
        return p[0]*np.log(C + p[7]) + p[0]*np.log(C - G + p[7]) + p[0]*np.log(C*p[1] + G*p[8] + p[6]) + p[2]*np.log(C + p[4]) + p[3]*np.log(C + G + p[4]) + p[5]

    return model(C, G, p)


def split_1(C, G):
    """Split 1: the PySR's final equation, its code as written, with the constants fitted on this split's training bins."""
    p = np.array([-0.0009836313069371916, -0.002100351045782026, 0.0014887035103701848, 1.53812379578508, 11.043571221602013, 11.043800928758424, 15.165674043999795, 16.33328457024379])

    # PySR retracked30_speed_x0_01 on split 1 (rows in /home/dver/Documents/chemoeqmaster/chemoeqprimitive/data_retracked30, bins weighted equal): best hall-of-fame program by val score
    # score 0.030477 (val gain 0.030501 minus penalty), train gain 0.025006 bits/bin
    # 8 parameters, 160 syntax-tree nodes (chemoeq count)
    # equation (constants fitted on train): speed = -0.0014887035103701848*G + tanh(G - ((G - 1*(-0.002100351045782026))*11.043800928758424*G - (C - 1*11.043571221602013))) + tanh(C + C - 1*16.33328457024379) + tanh((C + C)*C*(-0.0009836313069371916) + C + G - 1*1.53812379578508) + 15.165674043999795


    def model(C, G, p):
        return -G*p[2] + p[6] + np.tanh(2*C - p[7]) + np.tanh(C - G*p[5]*(G - p[1]) + G - p[4]) + np.tanh(C*p[0]*(C + C) + C + G - p[3])

    return model(C, G, p)


def split_2(C, G):
    """Split 2: the PySR's final equation, its code as written, with the constants fitted on this split's training bins."""
    p = np.array([-1.4136727832753582, -34.835918121714265, -6.330063565068247, 14.971916343869005, 9.687911658987474])

    # PySR retracked30_speed_x0_01 on split 2 (rows in /home/dver/Documents/chemoeqmaster/chemoeqprimitive/data_retracked30, bins weighted equal): best hall-of-fame program by val score
    # score 0.014491 (val gain 0.014510 minus penalty), train gain 0.025072 bits/bin
    # 5 parameters, 145 syntax-tree nodes (chemoeq count)
    # equation (constants fitted on train): speed = -(-1.4136727832753582)*G/(-G - 34.835918121714265) + tanh(C*G) + tanh(C - G*G + G - 6.330063565068247) + tanh(C - G - G - (C*G + G) - 1*9.687911658987474) + 14.971916343869005


    def model(C, G, p):
        return -G*p[0]/(-G + p[1]) + p[3] + np.tanh(C*G) + np.tanh(C - G*G + G + p[2]) - np.tanh(C*G - C + 3*G + p[4])

    return model(C, G, p)


def split_3(C, G):
    """Split 3: the PySR's final equation, its code as written, with the constants fitted on this split's training bins."""
    p = np.array([-12.275255203080361, -1767.4760014155072, 14.80742113178367, 21098.1648029037, 2615.7503034453707, 3.1368120698757798])

    # PySR retracked30_speed_x0_01 on split 3 (rows in /home/dver/Documents/chemoeqmaster/chemoeqprimitive/data_retracked30, bins weighted equal): best hall-of-fame program by val score
    # score 0.028833 (val gain 0.028858 minus penalty), train gain 0.027151 bits/bin
    # 6 parameters, 196 syntax-tree nodes (chemoeq count)
    # equation (constants fitted on train): speed = tanh(G*G/(C + G*(-G + G*G) + G*G*G - (C - G + G*G + G) - 1767.4760014155072) + 2615.7503034453707/(C + C + G*G*G*(-G - G + G*G)*(-G + G + G) + G + 21098.1648029037/(-C*G + C + C - 12.275255203080361)))*3.1368120698757798 + 14.80742113178367


    def model(C, G, p):
        return p[2] + p[5]*np.tanh(G**2/(C + G*(-G + G*G) + G*G*G + p[1] - (C - G + G*G + G)) + p[4]/(2*C + G*G*G*(-G - G + G*G)*(-G + G + G) + G + p[3]/(-C*G + 2*C + p[0])))

    return model(C, G, p)


def split_4(C, G):
    """Split 4: the PySR's final equation, its code as written, with the constants fitted on this split's training bins."""
    p = np.array([-1.4643988112439346, 0.00036179018140437754, 2.4223870538427903, 2.5750811864156153, 5.643425743076674, 5.924638779300536])

    # PySR retracked30_speed_x0_01 on split 4 (rows in /home/dver/Documents/chemoeqmaster/chemoeqprimitive/data_retracked30, bins weighted equal): best hall-of-fame program by val score
    # score 0.024860 (val gain 0.024882 minus penalty), train gain 0.029320 bits/bin
    # 6 parameters, 157 syntax-tree nodes (chemoeq count)
    # equation (constants fitted on train): speed = (-tanh((C - (2.4223870538427903 - G)*(-G + (-C + G)*(-G*G + G)))*0.00036179018140437754) + tanh(C/5.924638779300536 - G - 1.4643988112439346) + 5.643425743076674)*2.5750811864156153 + tanh(C - G*G)


    def model(C, G, p):
        return p[3]*(p[4] - np.tanh(p[1]*(C - (-G + p[2])*(-G + (-C + G)*(-G*G + G)))) + np.tanh(C/p[5] - G + p[0])) + np.tanh(C - G*G)

    return model(C, G, p)


def split_5(C, G):
    """Split 5: the PySR's final equation, its code as written, with the constants fitted on this split's training bins."""
    p = np.array([0.041720718934439724, 1203.8299948852841, 15.219701018830987, 17.27945123503446, 2303.477252663128, 3.1376770707997004, 7.0053424821573085])

    # PySR retracked30_speed_x0_01 on split 5 (rows in /home/dver/Documents/chemoeqmaster/chemoeqprimitive/data_retracked30, bins weighted equal): best hall-of-fame program by val score
    # score 0.023883 (val gain 0.023903 minus penalty), train gain 0.029438 bits/bin
    # 7 parameters, 136 syntax-tree nodes (chemoeq count)
    # equation (constants fitted on train): speed = tanh(-1*0.041720718934439724 + 2303.477252663128/(C - 1*17.27945123503446)) + tanh(-G + (1203.829994885284 - C)/(C - 1*7.0053424821573085)) + tanh(C - G*G - 1*3.1376770707997004) + 15.219701018830987


    def model(C, G, p):
        return p[2] - np.tanh(G - (-C + p[1])/(C - p[6])) - np.tanh(p[0] - p[4]/(C - p[3])) - np.tanh(-C + G*G + p[5])

    return model(C, G, p)


def split_6(C, G):
    """Split 6: the PySR's final equation, its code as written, with the constants fitted on this split's training bins."""
    p = np.array([-1.3314860143696559, -1.3492725149844782, -1.4695463365341308, -9.154061678102533, 11.367396332607834, 128.38951134557604, 22.6372595985444, 5.045320679296097, 6.441013656039473])

    # PySR retracked30_speed_x0_01 on split 6 (rows in /home/dver/Documents/chemoeqmaster/chemoeqprimitive/data_retracked30, bins weighted equal): best hall-of-fame program by val score
    # score 0.029919 (val gain 0.029942 minus penalty), train gain 0.030191 bits/bin
    # 9 parameters, 136 syntax-tree nodes (chemoeq count)
    # equation (constants fitted on train): speed = (tanh(G*G/(-1.3314860143696559) - (C/(((G - 9.154061678102533)*(C/(G - 1*128.38951134557604) + 22.6372595985444))) - 1.3492725149844782)) + 5.045320679296097)*tanh(C/(((G + 6.441013656039473)*(G - 1*(-1.4695463365341308))))) + 11.367396332607834


    def model(C, G, p):
        return p[4] + (p[7] - np.tanh(C/((G + p[3])*(C/(G - p[5]) + p[6])) - G**2/p[0] + p[1]))*np.tanh(C/((G - p[2])*(G + p[8])))

    return model(C, G, p)


def split_7(C, G):
    """Split 7: the PySR's final equation, its code as written, with the constants fitted on this split's training bins."""
    p = np.array([-11.214950364283293, -11.354994427903367, 0.9723062511130677, 3.6277573410954393, 3.8769041139481377, 9248.845767884242])

    # PySR retracked30_speed_x0_01 on split 7 (rows in /home/dver/Documents/chemoeqmaster/chemoeqprimitive/data_retracked30, bins weighted equal): best hall-of-fame program by val score
    # score 0.025244 (val gain 0.025260 minus penalty), train gain 0.028142 bits/bin
    # 6 parameters, 101 syntax-tree nodes (chemoeq count)
    # equation (constants fitted on train): speed = C*(3.6277573410954393 + 3.8769041139481377/(G + (C + C)/9248.845767884242 + 0.9723062511130677))/(C + 3.6277573410954393 + 3.8769041139481377/((C - 11.214950364283293)/9248.845767884242 + (C - 11.214950364283293)/9248.845767884242 + 0.9723062511130677)) - 1*(-11.354994427903367)


    def model(C, G, p):
        return C*(p[3] + p[4]/(G + p[2] + (C + C)/p[5]))/(C + p[3] + p[4]/(p[2] + 2*(C + p[0])/p[5])) - p[1]

    return model(C, G, p)


def split_8(C, G):
    """Split 8: the PySR's final equation, its code as written, with the constants fitted on this split's training bins."""
    p = np.array([-0.0002465682360373095, -0.000909971748118333, -0.32443973159726347, -1.306196659791555, -1.9658265376679944, 2.763638897393773, 4.592300803486966])

    # PySR retracked30_speed_x0_01 on split 8 (rows in /home/dver/Documents/chemoeqmaster/chemoeqprimitive/data_retracked30, bins weighted equal): best hall-of-fame program by val score
    # score 0.029277 (val gain 0.029293 minus penalty), train gain 0.025924 bits/bin
    # 7 parameters, 95 syntax-tree nodes (chemoeq count)
    # equation (constants fitted on train): speed = (G*(-0.000909971748118333) + exp(C*(-0.0002465682360373095) + G*(-0.3244397315972635)) + tanh(C/(-1.306196659791555) + C - 1.9658265376679944) + 4.592300803486966)*2.763638897393773


    def model(C, G, p):
        return p[5]*(G*p[1] + p[6] + np.exp(C*p[0] + G*p[2]) + np.tanh(C + C/p[3] + p[4]))

    return model(C, G, p)


def split_9(C, G):
    """Split 9: the PySR's final equation, its code as written, with the constants fitted on this split's training bins."""
    p = np.array([-0.0006116814946443211, -0.9361571087939895, -3.2801125674811917, 0.0619237257087522, 0.810793179962405, 2.5746179878461657, 4.278892991265933])

    # PySR retracked30_speed_x0_01 on split 9 (rows in /home/dver/Documents/chemoeqmaster/chemoeqprimitive/data_retracked30, bins weighted equal): best hall-of-fame program by val score
    # score 0.031120 (val gain 0.031140 minus penalty), train gain 0.029108 bits/bin
    # 7 parameters, 132 syntax-tree nodes (chemoeq count)
    # equation (constants fitted on train): speed = (exp((C + 0.810793179962405)*(-0.0006116814946443211)) + 4.278892991265933)*((G - exp(G/(-0.0006116814946443211) + 4.278892991265933))*(-0.0006116814946443211) + tanh((C - 3.2801125674811917)*0.0619237257087522/(G + G*4.278892991265933 - 1*(-0.9361571087939895))) + 2.5746179878461657)


    def model(C, G, p):
        return (p[6] + np.exp(p[0]*(C + p[4])))*(p[0]*(G - np.exp(G/p[0] + p[6])) + p[5] + np.tanh(p[3]*(C + p[2])/(G*p[6] + G - p[1])))

    return model(C, G, p)


def split_10(C, G):
    """Split 10: the PySR's final equation, its code as written, with the constants fitted on this split's training bins."""
    p = np.array([-2.194536312822441, 0.046450443820553036, 0.048123158147003076, 14.979904930784961, 19.12039120837707, 24.29864957395796, 24.298853299622373, 55.37617579781949])

    # PySR retracked30_speed_x0_01 on split 10 (rows in /home/dver/Documents/chemoeqmaster/chemoeqprimitive/data_retracked30, bins weighted equal): best hall-of-fame program by val score
    # score 0.021397 (val gain 0.021418 minus penalty), train gain 0.031185 bits/bin
    # 8 parameters, 135 syntax-tree nodes (chemoeq count)
    # equation (constants fitted on train): speed = tanh(C - 1*19.12039120837707) + tanh(G - (C - 2.194536312822441)*(C*0.048123158147003076 - 1*24.29864957395796)) + tanh(-C + C - (C*(G - 1*55.37617579781949)*0.046450443820553036 + 24.298853299622373)) + 14.979904930784961


    def model(C, G, p):
        return p[3] + np.tanh(C - p[4]) + np.tanh(G - (C + p[0])*(C*p[2] - p[5])) - np.tanh(C*p[1]*(G - p[7]) + p[6])

    return model(C, G, p)


def split_11(C, G):
    """Split 11: the PySR's final equation, its code as written, with the constants fitted on this split's training bins."""
    p = np.array([-2.635838441288298, 14.889868648436714, 14.896538567468859, 14.969568660031467])

    # PySR retracked30_speed_x0_01 on split 11 (rows in /home/dver/Documents/chemoeqmaster/chemoeqprimitive/data_retracked30, bins weighted equal): best hall-of-fame program by val score
    # score 0.016987 (val gain 0.017009 minus penalty), train gain 0.024656 bits/bin
    # 4 parameters, 180 syntax-tree nodes (chemoeq count)
    # equation (constants fitted on train): speed = 14.889868648436714 - (tanh(G) - tanh((C + G - (G*G + G))*14.969568660031467*(G - (14.896538567468859 - C))*G) - tanh(C - (G*G*G*G - (C - 1*14.969568660031467))) - tanh(C*C*C - 2.635838441288298))


    def model(C, G, p):
        return p[1] - np.tanh(G) + np.tanh(G*p[3]*(C + G - p[2])*(C + G - (G*G + G))) + np.tanh(C*C*C + p[0]) - np.tanh(-2*C + G*G*G*G + p[3])

    return model(C, G, p)


def split_12(C, G):
    """Split 12: the PySR's final equation, its code as written, with the constants fitted on this split's training bins."""
    p = np.array([14.232721424555379, 15.655390989301825, 5.034320239103021, 7.612165613197353, 73.74982924596537])

    # PySR retracked30_speed_x0_01 on split 12 (rows in /home/dver/Documents/chemoeqmaster/chemoeqprimitive/data_retracked30, bins weighted equal): best hall-of-fame program by val score
    # score 0.023792 (val gain 0.023812 minus penalty), train gain 0.028223 bits/bin
    # 5 parameters, 150 syntax-tree nodes (chemoeq count)
    # equation (constants fitted on train): speed = -(tanh(7.612165613197353 - C) - tanh(C - 1*5.034320239103021)) + tanh((15.655390989301825 - G)*(C - 1*15.655390989301825)) + tanh(-C/7.612165613197353 - 1*5.034320239103021 + 73.74982924596537) + 14.23272142455538


    def model(C, G, p):
        return p[0] + np.tanh((C - p[1])*(-G + p[1])) + np.tanh(C - p[2]) + np.tanh(C - p[3]) - np.tanh(C/p[3] + p[2] - p[4])

    return model(C, G, p)


def split_13(C, G):
    """Split 13: the PySR's final equation, its code as written, with the constants fitted on this split's training bins."""
    p = np.array([-9.975346636999324, 14.903336127515606, 14.903337002185847, 14.940925706748516, 15.169868796076946, 15.17009656856159])

    # PySR retracked30_speed_x0_01 on split 13 (rows in /home/dver/Documents/chemoeqmaster/chemoeqprimitive/data_retracked30, bins weighted equal): best hall-of-fame program by val score
    # score 0.028438 (val gain 0.028460 minus penalty), train gain 0.022087 bits/bin
    # 6 parameters, 165 syntax-tree nodes (chemoeq count)
    # equation (constants fitted on train): speed = tanh((G + 14.903336127515606)*(C - G*G - G - 9.975346636999324)) + tanh((C + C/(-G - G - G + 14.903336127515606) - (14.903336127515606 - C))*(-G - (14.940925706748516 - G)*(C/(15.17009656856159 - (-C - 9.975346636999324)) - G) + 14.903337002185847)) + 15.169868796076946


    def model(C, G, p):
        return p[4] + np.tanh((G + p[1])*(C - G - G*G + p[0])) + np.tanh((2*C + C/(-3*G + p[1]) - p[1])*(-G + p[2] - (-G + p[3])*(C/(C - p[0] + p[5]) - G)))

    return model(C, G, p)


def split_14(C, G):
    """Split 14: the PySR's final equation, its code as written, with the constants fitted on this split's training bins."""
    p = np.array([-0.0009404318721117416, -0.0027736821747720054, -0.0743983808894861, 0.07472658607049006, 0.17591330614740677, 15.55067588398354, 2.6706760880568328, 6.501874113889833])

    # PySR retracked30_speed_x0_01 on split 14 (rows in /home/dver/Documents/chemoeqmaster/chemoeqprimitive/data_retracked30, bins weighted equal): best hall-of-fame program by val score
    # score 0.026910 (val gain 0.026928 minus penalty), train gain 0.031671 bits/bin
    # 8 parameters, 101 syntax-tree nodes (chemoeq count)
    # equation (constants fitted on train): speed = -0.0027736821747720054*G + (-log(2.6706760880568328*C*G + 6.5018741138898329) + log(0.07472658607049006*C*(C - 0.0743983808894861) + 0.17591330614740678))*exp(-0.0009404318721117416*C) + 15.55067588398354


    def model(C, G, p):
        return G*p[1] + p[5] + (-np.log(C*G*p[6] + p[7]) + np.log(C*p[3]*(C + p[2]) + p[4]))*np.exp(C*p[0])

    return model(C, G, p)


def split_15(C, G):
    """Split 15: the PySR's final equation, its code as written, with the constants fitted on this split's training bins."""
    p = np.array([0.4372191692852438, 0.6452836519010707, 0.9999963338457918, 14.747418906164238, 14.747418906164532])

    # PySR retracked30_speed_x0_01 on split 15 (rows in /home/dver/Documents/chemoeqmaster/chemoeqprimitive/data_retracked30, bins weighted equal): best hall-of-fame program by val score
    # score 0.027007 (val gain 0.027028 minus penalty), train gain 0.024952 bits/bin
    # 5 parameters, 160 syntax-tree nodes (chemoeq count)
    # equation (constants fitted on train): speed = -C + (C + tanh((14.747418906164238 - G)*(C - (14.747418906164238 - C))) + tanh(-(14.747418906164532 - C) - 1*0.6452836519010707 + 0.4372191692852438) + 14.747418906164238)*0.9999963338457918 - tanh(G) + tanh(C*C)


    def model(C, G, p):
        return -C + p[2]*(C + p[3] + np.tanh((2*C - p[3])*(-G + p[3])) + np.tanh(C + p[0] - p[1] - p[4])) - np.tanh(G) + np.tanh(C*C)

    return model(C, G, p)


def split_16(C, G):
    """Split 16: the PySR's final equation, its code as written, with the constants fitted on this split's training bins."""
    p = np.array([-0.00041132011040869484, -0.7953348686619613, -0.9373553765210318, -1.0046736796293527, -9.86959660297661e-05, 1.0278470885933904, 4.3471125064270435, 8.71603541687462])

    # PySR retracked30_speed_x0_01 on split 16 (rows in /home/dver/Documents/chemoeqmaster/chemoeqprimitive/data_retracked30, bins weighted equal): best hall-of-fame program by val score
    # score 0.033504 (val gain 0.033523 minus penalty), train gain 0.025295 bits/bin
    # 8 parameters, 115 syntax-tree nodes (chemoeq count)
    # equation (constants fitted on train): speed = (exp(C*(-0.00041132011040869484) - 1.0046736796293527/(-G - G - 0.7953348686619613)) + 4.3471125064270435)*tanh(C*(-0.9373553765210318) + C) + exp(G*G*(-9.86959660297661e-5) + 1.0278470885933904) + 8.71603541687462


    def model(C, G, p):
        return p[7] + (p[6] + np.exp(C*p[0] + p[3]/(-2*G + p[1])))*np.tanh(C*p[2] + C) + np.exp(G**2*p[4] + p[5])

    return model(C, G, p)


def split_17(C, G):
    """Split 17: the PySR's final equation, its code as written, with the constants fitted on this split's training bins."""
    p = np.array([-0.09938925477030207, -6.626672151810673, 0.0009080140764007799, 1.1723551047588852, 19.41196389502213, 2.073317220731567, 8.206243869659128])

    # PySR retracked30_speed_x0_01 on split 17 (rows in /home/dver/Documents/chemoeqmaster/chemoeqprimitive/data_retracked30, bins weighted equal): best hall-of-fame program by val score
    # score 0.019634 (val gain 0.019650 minus penalty), train gain 0.030249 bits/bin
    # 7 parameters, 93 syntax-tree nodes (chemoeq count)
    # equation (constants fitted on train): speed = -6.6266721518106725*exp(-0.09938925477030207*C + 2.07331722073157*G) - log(0.0009080140764007799*C + 1.1723551047588853*G + 8.206243869659128) + 19.41196389502213 + exp(-3*G)


    def model(C, G, p):
        return p[1]*np.exp(C*p[0] + G*p[5]) + p[4] - np.log(C*p[2] + G*p[3] + p[6]) + np.exp(-3*G)

    return model(C, G, p)


def split_18(C, G):
    """Split 18: the PySR's final equation, its code as written, with the constants fitted on this split's training bins."""
    p = np.array([-0.07669426573829534, -0.22549996945199957, -0.42591192408405687, 0.0007436193432774587, 0.08079583800634875, 14.273794805616353, 319.2704527763103, 5.891107702872952, 5.911611009344434, 5034.288729175871])

    # PySR retracked30_speed_x0_01 on split 18 (rows in /home/dver/Documents/chemoeqmaster/chemoeqprimitive/data_retracked30, bins weighted equal): best hall-of-fame program by val score
    # score 0.035243 (val gain 0.035266 minus penalty), train gain 0.026959 bits/bin
    # 10 parameters, 135 syntax-tree nodes (chemoeq count)
    # equation (constants fitted on train): speed = -0.07669426573829534*log(G + 0.0007436193432774587) - 0.22549996945199957*log(C**2 + 5034.288729175871*G*(G**2 + 319.2704527763103*G) - G + 5.891107702872952) + 5.911611009344434*tanh(0.08079583800634875*C - 0.42591192408405687) + 14.273794805616353


    def model(C, G, p):
        return p[0]*np.log(G + p[3]) + p[1]*np.log(C**2 + G*p[9]*(G**2 + G*p[6]) - G + p[7]) + p[5] + p[8]*np.tanh(C*p[4] + p[2])

    return model(C, G, p)


def split_19(C, G):
    """Split 19: the PySR's final equation, its code as written, with the constants fitted on this split's training bins."""
    p = np.array([-10.07593475678314, 0.18711747745684942, 0.9997787737992209, 1.568868255548912, 1192.01706625418, 1192.0191064309518, 9.654975392731016])

    # PySR retracked30_speed_x0_01 on split 19 (rows in /home/dver/Documents/chemoeqmaster/chemoeqprimitive/data_retracked30, bins weighted equal): best hall-of-fame program by val score
    # score 0.024787 (val gain 0.024806 minus penalty), train gain 0.026103 bits/bin
    # 7 parameters, 123 syntax-tree nodes (chemoeq count)
    # equation (constants fitted on train): speed = (tanh((C - 1*1192.01706625418)/(-C - G + 0.9997787737992209)) - tanh(-C + G*(-C + G*G + 1192.0191064309518)*0.18711747745684942 - 1*(-10.07593475678314)) + 9.654975392731016)*1.568868255548912


    def model(C, G, p):
        return p[3]*(p[6] + np.tanh((C - p[4])/(-C - G + p[2])) + np.tanh(C - G*p[1]*(-C + G*G + p[5]) + p[0]))

    return model(C, G, p)


def split_20(C, G):
    """Split 20: the PySR's final equation, its code as written, with the constants fitted on this split's training bins."""
    p = np.array([-0.9655742157782149, -20.05840625302334, 1.5891795493104102, 1.7484697617390899, 1.8501239097298656, 14.495447984050644, 15.242316350439124, 465.27069228912063, 465.27088236173125])

    # PySR retracked30_speed_x0_01 on split 20 (rows in /home/dver/Documents/chemoeqmaster/chemoeqprimitive/data_retracked30, bins weighted equal): best hall-of-fame program by val score
    # score 0.029380 (val gain 0.029403 minus penalty), train gain 0.027371 bits/bin
    # 9 parameters, 141 syntax-tree nodes (chemoeq count)
    # equation (constants fitted on train): speed = (tanh((465.27088236173125 - G*G)/(C - 20.05840625302334)) + tanh(465.27069228912063/(G - (1.7484697617390899 - C/1.8501239097298656) - (-0.9655742157782149)*(-C*G + C + C)/14.495447984050644)))*1.5891795493104102 + 15.242316350439124


    def model(C, G, p):
        return p[2]*(np.tanh(p[7]/(C/p[4] + G - p[0]*(-C*G + C + C)/p[5] - p[3])) + np.tanh((-G*G + p[8])/(C + p[1]))) + p[6]

    return model(C, G, p)


def split_21(C, G):
    """Split 21: the PySR's final equation, its code as written, with the constants fitted on this split's training bins."""
    p = np.array([-0.00027353764673545915, -0.000533719513905492, -0.0006064139532503942, -13.827595343341866, -13.827596288829394, -7.492769605074474, 0.01232849217071075, 1.8950151416301606e-06])

    # PySR retracked30_speed_x0_01 on split 21 (rows in /home/dver/Documents/chemoeqmaster/chemoeqprimitive/data_retracked30, bins weighted equal): best hall-of-fame program by val score
    # score 0.028330 (val gain 0.028354 minus penalty), train gain 0.028387 bits/bin
    # 8 parameters, 157 syntax-tree nodes (chemoeq count)
    # equation (constants fitted on train): speed = -(C*1.8950151416301606e-6 - (-(-(exp(C*(-0.0006064139532503942)) - tanh(C*0.01232849217071075*G - G - (C - 13.827596288829394))) + exp(C/(-0.000533719513905492))) + tanh(C - 7.492769605074474)) - 13.827595343341866) + exp((C*G + C)*(-0.00027353764673545915))


    def model(C, G, p):
        return -C*p[7] - p[3] - np.exp(C/p[1]) + np.exp(C*p[2]) + np.exp(p[0]*(C*G + C)) + np.tanh(C + p[5]) + np.tanh(-C*G*p[6] + C + G + p[4])

    return model(C, G, p)


def split_22(C, G):
    """Split 22: the PySR's final equation, its code as written, with the constants fitted on this split's training bins."""
    p = np.array([-9.492029149920924, -9.533042342613175, -9.553241931214947, 14.07267252196816, 14.146353840201792, 14.200963707448182])

    # PySR retracked30_speed_x0_01 on split 22 (rows in /home/dver/Documents/chemoeqmaster/chemoeqprimitive/data_retracked30, bins weighted equal): best hall-of-fame program by val score
    # score 0.026650 (val gain 0.026675 minus penalty), train gain 0.022475 bits/bin
    # 6 parameters, 185 syntax-tree nodes (chemoeq count)
    # equation (constants fitted on train): speed = -(G/(G*(G + G) - 9.533042342613175) + tanh(C/(G - 1*14.146353840201792) + G) - tanh(C + C - (G - G*(C*G + C + C + C - G*G*G)/(G + G - 1*14.07267252196816)) - 9.492029149920924) - 1*14.200963707448182) + tanh(C - 9.553241931214947)


    def model(C, G, p):
        return -G/(G*(G + G) + p[1]) + p[5] + np.tanh(C + p[2]) - np.tanh(C/(G - p[4]) + G) + np.tanh(2*C - G + G*(C*G + C + C + C - G*G*G)/(2*G - p[3]) + p[0])

    return model(C, G, p)


def split_23(C, G):
    """Split 23: the PySR's final equation, its code as written, with the constants fitted on this split's training bins."""
    p = np.array([-0.43149048168067333, -0.5099555315749291, -20.894370518647694, -20.894861208809775, -54.75850183080346, -61.348575088889376, 15.504134411473942, 15.661828094214373, 15.662168198688544, 3.0645272602353733])

    # PySR retracked30_speed_x0_01 on split 23 (rows in /home/dver/Documents/chemoeqmaster/chemoeqprimitive/data_retracked30, bins weighted equal): best hall-of-fame program by val score
    # score 0.026433 (val gain 0.026456 minus penalty), train gain 0.028762 bits/bin
    # 10 parameters, 125 syntax-tree nodes (chemoeq count)
    # equation (constants fitted on train): speed = tanh((-(-0.5099555315749291)*G*(G - 20.894370518647694) - 54.75850183080346)/(C*(-61.34857508888938)/(-C/(-G - 0.43149048168067333) - 20.894861208809775) - (C - G)/15.662168198688544 + 15.661828094214373))*3.0645272602353733 + 15.504134411473942


    def model(C, G, p):
        return p[6] + p[9]*np.tanh((-G*p[1]*(G + p[2]) + p[4])/(C*p[5]/(-C/(-G + p[0]) + p[3]) + p[7] - (C - G)/p[8]))

    return model(C, G, p)


def split_24(C, G):
    """Split 24: the PySR's final equation, its code as written, with the constants fitted on this split's training bins."""
    p = np.array([0.040645116625201066, 0.9999976255491662, 14.974301805437833, 541.7172856577147, 9.649568483709087])

    # PySR retracked30_speed_x0_01 on split 24 (rows in /home/dver/Documents/chemoeqmaster/chemoeqprimitive/data_retracked30, bins weighted equal): best hall-of-fame program by val score
    # score 0.028652 (val gain 0.028673 minus penalty), train gain 0.027425 bits/bin
    # 5 parameters, 164 syntax-tree nodes (chemoeq count)
    # equation (constants fitted on train): speed = -C + C*0.9999976255491662 + (-C + C + tanh((14.974301805437833 - C)*(G - 1*14.974301805437833)))*0.9999976255491662 + tanh(C) + tanh(G) + tanh((541.7172856577147 - C)*(C - 1*9.649568483709087)) + 0.040645116625201066 + 14.974301805437833


    def model(C, G, p):
        return C*p[1] - C + p[0] + p[1]*np.tanh((-C + p[2])*(G - p[2])) + p[2] + np.tanh(C) + np.tanh(G) + np.tanh((-C + p[3])*(C - p[4]))

    return model(C, G, p)


def split_25(C, G):
    """Split 25: the PySR's final equation, its code as written, with the constants fitted on this split's training bins."""
    p = np.array([-0.0009563510149453092, -0.004011365146259674, -0.14546981265604556, -6.866639086464574, 0.0001852283435197748, 0.008022730292519348, 14.013178435771033, 19.222859122399573, 2.8103737679142284])

    # PySR retracked30_speed_x0_01 on split 25 (rows in /home/dver/Documents/chemoeqmaster/chemoeqprimitive/data_retracked30, bins weighted equal): best hall-of-fame program by val score
    # score 0.031985 (val gain 0.032006 minus penalty), train gain 0.026243 bits/bin
    # 9 parameters, 115 syntax-tree nodes (chemoeq count)
    # equation (constants fitted on train): speed = -exp(-0.004011365146259674*C + 0.008022730292519348*G) + 2.8103737679142286*exp(-0.0009563510149453092*C - G) - log(0.0001852283435197748*C + G + 14.013178435771033) + 19.222859122399573 - 6.8666390864645741*exp(-0.14546981265604556*C)


    def model(C, G, p):
        return p[3]*np.exp(C*p[2]) + p[7] + p[8]*np.exp(C*p[0] - G) - np.exp(C*p[1] + G*p[5]) - np.log(C*p[4] + G + p[6])

    return model(C, G, p)


def split_26(C, G):
    """Split 26: the PySR's final equation, its code as written, with the constants fitted on this split's training bins."""
    p = np.array([1.2344916058707291, 11.881557712958886, 12.121557270004406, 13.823669217579967, 596.0977724774202])

    # PySR retracked30_speed_x0_01 on split 26 (rows in /home/dver/Documents/chemoeqmaster/chemoeqprimitive/data_retracked30, bins weighted equal): best hall-of-fame program by val score
    # score 0.026281 (val gain 0.026299 minus penalty), train gain 0.027638 bits/bin
    # 5 parameters, 131 syntax-tree nodes (chemoeq count)
    # equation (constants fitted on train): speed = (tanh(C - (12.121557270004406 - C)) + tanh(-C*(C/596.0977724774202 + G*G) + C) + tanh(C - G*G - 1*13.823669217579967) + 11.881557712958886)*1.2344916058707291


    def model(C, G, p):
        return p[0]*(p[1] + np.tanh(2*C - p[2]) - np.tanh(C*(C/p[4] + G*G) - C) - np.tanh(-C + G*G + p[3]))

    return model(C, G, p)


def split_27(C, G):
    """Split 27: the PySR's final equation, its code as written, with the constants fitted on this split's training bins."""
    p = np.array([-25.69067412561393, 0.000407732134819058, 14.463999802828896])

    # PySR retracked30_speed_x0_01 on split 27 (rows in /home/dver/Documents/chemoeqmaster/chemoeqprimitive/data_retracked30, bins weighted equal): best hall-of-fame program by val score
    # score 0.027569 (val gain 0.027586 minus penalty), train gain 0.026146 bits/bin
    # 3 parameters, 142 syntax-tree nodes (chemoeq count)
    # equation (constants fitted on train): speed = tanh(C - 25.69067412561393) + tanh(C - (C*0.000407732134819058*C + G*G*G*G + G)) + tanh(C*(C - G*G) - C + G - 25.69067412561393) + 14.463999802828896


    def model(C, G, p):
        return p[2] + np.tanh(C + p[0]) + np.tanh(C*(C - G*G) - C + G + p[0]) - np.tanh(C**2*p[1] - C + G + G*G*G*G)

    return model(C, G, p)


def split_28(C, G):
    """Split 28: the PySR's final equation, its code as written, with the constants fitted on this split's training bins."""
    p = np.array([-0.7432290515804622, -15.386909784536495, -24.547260382562772, -9.150825724556574, -9.15265219718556, 0.42765229048065306, 1703.1927831960709, 1703.192804906535])

    # PySR retracked30_speed_x0_01 on split 28 (rows in /home/dver/Documents/chemoeqmaster/chemoeqprimitive/data_retracked30, bins weighted equal): best hall-of-fame program by val score
    # score 0.024943 (val gain 0.024965 minus penalty), train gain 0.029650 bits/bin
    # 8 parameters, 144 syntax-tree nodes (chemoeq count)
    # equation (constants fitted on train): speed = tanh(-0.7432290515804622 + 1703.192804906535/(C - 9.15265219718556))/tanh(G + G + 0.42765229048065306) + tanh(C - (G + G)*(G + 1703.1927831960709/(C - 9.150825724556574)) - 24.547260382562772) - 1*(-15.386909784536495)


    def model(C, G, p):
        return -p[1] + np.tanh(C + p[2] - (G + G)*(G + p[6]/(C + p[3]))) + np.tanh(p[0] + p[7]/(C + p[4]))/np.tanh(2*G + p[5])

    return model(C, G, p)


def split_29(C, G):
    """Split 29: the PySR's final equation, its code as written, with the constants fitted on this split's training bins."""
    p = np.array([-5.08525317995962, 0.9999969593619149, 1.901999351058272, 14.780756817700057, 14.780756817710948, 9.877220749102321])

    # PySR retracked30_speed_x0_01 on split 29 (rows in /home/dver/Documents/chemoeqmaster/chemoeqprimitive/data_retracked30, bins weighted equal): best hall-of-fame program by val score
    # score 0.024022 (val gain 0.024044 minus penalty), train gain 0.025682 bits/bin
    # 6 parameters, 161 syntax-tree nodes (chemoeq count)
    # equation (constants fitted on train): speed = -C + (C + tanh(C/(14.780756817710948 - G)) + 1.901999351058272/(1.901999351058272 - (-5.08525317995962)*(G + G*G + exp(-C + G))))*0.9999969593619149 - exp(-C + G) - exp(-C + G) + tanh(C - (9.877220749102321 + 9.877220749102321)) + 14.780756817700057


    def model(C, G, p):
        return -C + p[1]*(C + p[2]/(-p[0]*(G + G*G + np.exp(-C + G)) + p[2]) + np.tanh(C/(-G + p[4]))) + p[3] - 2*np.exp(-C + G) + np.tanh(C - 2*p[5])

    return model(C, G, p)


MODELS = {0: split_0, 1: split_1, 2: split_2, 3: split_3, 4: split_4, 5: split_5, 6: split_6, 7: split_7, 8: split_8, 9: split_9, 10: split_10, 11: split_11, 12: split_12, 13: split_13, 14: split_14, 15: split_15, 16: split_16, 17: split_17, 18: split_18, 19: split_19, 20: split_20, 21: split_21, 22: split_22, 23: split_23, 24: split_24, 25: split_25, 26: split_26, 27: split_27, 28: split_28, 29: split_29}
```
