## Supplemental file 1 for "Understanding chemotaxis through AI-guided equation discovery from quantitative experimental data": S26_pysr_speed_complexity_penalty_x0_1.py

```
"""S26 Table as Python: PySR equations for speed, complexity penalty ×0.1.

split_<r>(C, G) gives the predicted speed (µm/min) of split r (30 splits: 0-29); C is the concentration in nM, G the
gradient in nM/um, both NumPy arrays (or numbers). Each function holds the program exactly as it was written,
called with its fitted constants p.
"""
import math

import numpy as np


def split_0(C, G):
    """Split 0: the PySR's final equation, its code as written, with the constants fitted on this split's training bins."""
    p = np.array([0.00036524863927204213, 15.455641391575728, 15.812245013847672, 4.826745882823266])

    # PySR retracked30_speed_x0_1 on split 0 (rows in /home/dver/Documents/chemoeqmaster/chemoeqprimitive/data_retracked30, bins weighted equal): best hall-of-fame program by val score
    # score 0.023081 (val gain 0.023235 minus penalty), train gain 0.024741 bits/bin
    # 4 parameters, 114 syntax-tree nodes (chemoeq count)
    # equation (constants fitted on train): speed = tanh(C - G*G - 1*4.826745882823266) + tanh(C - G*G*G*G + (-C*C + G)*0.00036524863927204213 - 1*15.812245013847672) + 15.455641391575728


    def model(C, G, p):
        return p[1] - np.tanh(-C + G*G + p[3]) + np.tanh(C - G*G*G*G + p[0]*(-C*C + G) - p[2])

    return model(C, G, p)


def split_1(C, G):
    """Split 1: the PySR's final equation, its code as written, with the constants fitted on this split's training bins."""
    p = np.array([-10.244236487647056, -574.1966043756275, 1.833837743836909, 16.167589021915333])

    # PySR retracked30_speed_x0_1 on split 1 (rows in /home/dver/Documents/chemoeqmaster/chemoeqprimitive/data_retracked30, bins weighted equal): best hall-of-fame program by val score
    # score 0.030849 (val gain 0.030970 minus penalty), train gain 0.022529 bits/bin
    # 4 parameters, 81 syntax-tree nodes (chemoeq count)
    # equation (constants fitted on train): speed = -(exp(C/(-10.244236487647056) + 1.833837743836909) + tanh(C - 574.1966043756275)) + exp(G*G/(-574.1966043756275)) + 16.167589021915333


    def model(C, G, p):
        return p[3] + np.exp(G**2/p[1]) - np.exp(C/p[0] + p[2]) - np.tanh(C + p[1])

    return model(C, G, p)


def split_2(C, G):
    """Split 2: the PySR's final equation, its code as written, with the constants fitted on this split's training bins."""
    p = np.array([-1.009906012531599, 0.2923335098938622, 0.359830966016705, 0.37295417303775447, 1.0018883680628277, 25.259656279683888, 25.26452194756306, 25.26456556909796, 5.504216964722014])

    # PySR retracked30_speed_x0_1 on split 2 (rows in /home/dver/Documents/chemoeqmaster/chemoeqprimitive/data_retracked30, bins weighted equal): best hall-of-fame program by val score
    # score 0.021044 (val gain 0.021243 minus penalty), train gain 0.028960 bits/bin
    # 9 parameters, 109 syntax-tree nodes (chemoeq count)
    # equation (constants fitted on train): speed = (-tanh(G*G/(C - 1.009906012531599) + 25.26452194756306/(0.2923335098938622 - C/25.26456556909796)) + 5.504216964722014 - 1.0018883680628277/(25.259656279683888 - G/0.37295417303775447))/0.359830966016705


    def model(C, G, p):
        return (-p[4]/(-G/p[3] + p[5]) + p[8] - np.tanh(G**2/(C + p[0]) + p[6]/(-C/p[7] + p[1])))/p[2]

    return model(C, G, p)


def split_3(C, G):
    """Split 3: the PySR's final equation, its code as written, with the constants fitted on this split's training bins."""
    p = np.array([0.06817623307668895, 0.5264352479218763, 11.761502629797205, 18.166118026522867, 3546.897407367876])

    # PySR retracked30_speed_x0_1 on split 3 (rows in /home/dver/Documents/chemoeqmaster/chemoeqprimitive/data_retracked30, bins weighted equal): best hall-of-fame program by val score
    # score 0.031524 (val gain 0.031654 minus penalty), train gain 0.026729 bits/bin
    # 5 parameters, 80 syntax-tree nodes (chemoeq count)
    # equation (constants fitted on train): speed = 0.5264352479218763*(18.166118026522867 - log(C + 3546.897407367876*G + 0.5264352479218763))*tanh(0.068176233076688954*C) + 11.761502629797204


    def model(C, G, p):
        return p[1]*(p[3] - np.log(C + G*p[4] + p[1]))*np.tanh(C*p[0]) + p[2]

    return model(C, G, p)


def split_4(C, G):
    """Split 4: the PySR's final equation, its code as written, with the constants fitted on this split's training bins."""
    p = np.array([-13.758803760786744, 0.0031378683847077165, 0.004029705389147138, 13.80413030129774, 16.288358031647192, 3.7587795137896634])

    # PySR retracked30_speed_x0_1 on split 4 (rows in /home/dver/Documents/chemoeqmaster/chemoeqprimitive/data_retracked30, bins weighted equal): best hall-of-fame program by val score
    # score 0.023853 (val gain 0.024052 minus penalty), train gain 0.027155 bits/bin
    # 6 parameters, 139 syntax-tree nodes (chemoeq count)
    # equation (constants fitted on train): speed = -0.0031378683847077165*G + tanh(C) + tanh(3.7587795137896634 - 0.004029705389147138*C) + tanh(C - 1*16.288358031647192) + tanh(C + C - 13.758803760786744) + 13.80413030129774


    def model(C, G, p):
        return -G*p[1] + p[3] + np.tanh(C) + np.tanh(C - p[4]) + np.tanh(2*C + p[0]) - np.tanh(C*p[2] - p[5])

    return model(C, G, p)


def split_5(C, G):
    """Split 5: the PySR's final equation, its code as written, with the constants fitted on this split's training bins."""
    p = np.array([-3.4807519758244823, 1.6533381498115214, 2.83318477270957, 22.264988380412465, 221.62641288678245, 28.552948961824903])

    # PySR retracked30_speed_x0_1 on split 5 (rows in /home/dver/Documents/chemoeqmaster/chemoeqprimitive/data_retracked30, bins weighted equal): best hall-of-fame program by val score
    # score 0.024936 (val gain 0.025108 minus penalty), train gain 0.029410 bits/bin
    # 6 parameters, 112 syntax-tree nodes (chemoeq count)
    # equation (constants fitted on train): speed = -3.480751975824482*log(C + 28.552948961824903) + 2.83318477270957*log(C + G + 1.6533381498115213) + 2.83318477270957*tanh(221.62641288678245*G/(2.83318477270957 - 2*C)) + 22.26498838041247


    def model(C, G, p):
        return p[0]*np.log(C + p[5]) + p[2]*np.log(C + G + p[1]) + p[2]*np.tanh(G*p[4]/(-2*C + p[2])) + p[3]

    return model(C, G, p)


def split_6(C, G):
    """Split 6: the PySR's final equation, its code as written, with the constants fitted on this split's training bins."""
    p = np.array([-3.374687235701115e-06, 15.343631394803793, 24.449577322317833, 5.9916355617800304e-05])

    # PySR retracked30_speed_x0_1 on split 6 (rows in /home/dver/Documents/chemoeqmaster/chemoeqprimitive/data_retracked30, bins weighted equal): best hall-of-fame program by val score
    # score 0.022964 (val gain 0.023157 minus penalty), train gain 0.026117 bits/bin
    # 4 parameters, 153 syntax-tree nodes (chemoeq count)
    # equation (constants fitted on train): speed = (C + G*24.449577322317833)*(-3.374687235701115e-6) + tanh(C - (G*G*(C - 1*15.343631394803793 + 24.449577322317833)*5.9916355617800304e-5*C + G + G*24.449577322317833 + 24.449577322317833)) + tanh(C*C - (C + C) - 1*24.449577322317833) + 15.343631394803793


    def model(C, G, p):
        return p[0]*(C + G*p[2]) + p[1] - np.tanh(-C*C + 2*C + p[2]) - np.tanh(C*G**2*p[3]*(C - p[1] + p[2]) - C + G*p[2] + G + p[2])

    return model(C, G, p)


def split_7(C, G):
    """Split 7: the PySR's final equation, its code as written, with the constants fitted on this split's training bins."""
    p = np.array([-0.061182127495350944, -0.15607051047563136, -6.407360345990145, 0.11672962255236502, 12.547774303277091, 6.407360345990145, 7.154398413490156, 8.009170508014549])

    # PySR retracked30_speed_x0_1 on split 7 (rows in /home/dver/Documents/chemoeqmaster/chemoeqprimitive/data_retracked30, bins weighted equal): best hall-of-fame program by val score
    # score 0.028903 (val gain 0.029136 minus penalty), train gain 0.034810 bits/bin
    # 8 parameters, 153 syntax-tree nodes (chemoeq count)
    # equation (constants fitted on train): speed = 12.54777430327709*log(C + G**2 + 7.154398413490156)/log(0.116729622552365*C - 0.1560705104756314*C/(G - 6.407360345990145) + 2*G + (G - 0.061182127495350944)*(C/(C*G**2 + 6.407360345990145) + G + (C*G + 2*C)/(C*G + 6.407360345990145)) + 8.009170508014549)


    def model(C, G, p):
        return p[4]*np.log(C + G**2 + p[6])/np.log(C*p[1]/(G + p[2]) + C*p[3] + 2*G + p[7] + (G + p[0])*(C/(C*G**2 + p[5]) + G + (C*G + 2*C)/(C*G + p[5])))

    return model(C, G, p)


def split_8(C, G):
    """Split 8: the PySR's final equation, its code as written, with the constants fitted on this split's training bins."""
    p = np.array([-0.0004759549222672852, -0.06455548932117676, -1.4165315897952078, -1.6612263651719148, 14.953564131038565, 4.201641166669779, 4.204985543993807, 4.227974429768173])

    # PySR retracked30_speed_x0_1 on split 8 (rows in /home/dver/Documents/chemoeqmaster/chemoeqprimitive/data_retracked30, bins weighted equal): best hall-of-fame program by val score
    # score 0.031968 (val gain 0.032189 minus penalty), train gain 0.030032 bits/bin
    # 8 parameters, 141 syntax-tree nodes (chemoeq count)
    # equation (constants fitted on train): speed = 14.953564131038565 + 4.227974429768173/(-(-G + exp(G/4.201641166669779)) - (exp(G*(-C + G + G - 1.4165315897952078))*C*(-0.0004759549222672852) + exp(-G*(C*G + G) + G)) + exp((C - 1*(-1.6612263651719148))/(C - 1*4.204985543993807) - 0.06455548932117676))


    def model(C, G, p):
        return p[4] + p[7]/(-C*p[0]*np.exp(G*(-C + 2*G + p[2])) + G - np.exp(G/p[5]) + np.exp(p[1] + (C - p[3])/(C - p[6])) - np.exp(-G*(C*G + G) + G))

    return model(C, G, p)


def split_9(C, G):
    """Split 9: the PySR's final equation, its code as written, with the constants fitted on this split's training bins."""
    p = np.array([-17.134505990107797, -17.212387718606777, -17.212735323496304, 14.471002775840894, 14.93096215139522, 567.0202778309726, 567.0203510302945])

    # PySR retracked30_speed_x0_1 on split 9 (rows in /home/dver/Documents/chemoeqmaster/chemoeqprimitive/data_retracked30, bins weighted equal): best hall-of-fame program by val score
    # score 0.030511 (val gain 0.030759 minus penalty), train gain 0.030009 bits/bin
    # 7 parameters, 178 syntax-tree nodes (chemoeq count)
    # equation (constants fitted on train): speed = tanh(C*(567.0202778309726 - C)) + tanh(C - G*G) + tanh(C*G/(14.93096215139522 - G) - (C - (C + C - 17.134505990107797))) + tanh(C + C - G*(567.0203510302945 - (C - 17.212387718606777)) - 17.212735323496304) + 14.471002775840894


    def model(C, G, p):
        return p[3] + np.tanh(C*(-C + p[5])) + np.tanh(C - G*G) + np.tanh(2*C - G*(-C - p[1] + p[6]) + p[2]) + np.tanh(C*G/(-G + p[4]) + C + p[0])

    return model(C, G, p)


def split_10(C, G):
    """Split 10: the PySR's final equation, its code as written, with the constants fitted on this split's training bins."""
    p = np.array([-0.0024928682643492236, -0.8733843283159758, -1.8111109258202454e-06, -2.129334983524525, 15.888323359187021, 593.0313078758979])

    # PySR retracked30_speed_x0_1 on split 10 (rows in /home/dver/Documents/chemoeqmaster/chemoeqprimitive/data_retracked30, bins weighted equal): best hall-of-fame program by val score
    # score 0.020500 (val gain 0.020704 minus penalty), train gain 0.032345 bits/bin
    # 6 parameters, 144 syntax-tree nodes (chemoeq count)
    # equation (constants fitted on train): speed = C*(-1.8111109258202454e-6) + G*(-0.0024928682643492236) + tanh((C - 1*593.0313078758979)*(G - (C - 1*15.888323359187021))) + tanh(C - 2.129334983524525) + tanh(C - (15.888323359187021 - C)) - 0.8733843283159758 + 15.888323359187021


    def model(C, G, p):
        return C*p[2] + G*p[0] + p[1] + p[4] + np.tanh((C - p[5])*(-C + G + p[4])) + np.tanh(C + p[3]) + np.tanh(2*C - p[4])

    return model(C, G, p)


def split_11(C, G):
    """Split 11: the PySR's final equation, its code as written, with the constants fitted on this split's training bins."""
    p = np.array([-1.7675038965983951, -1.876966042719094, -1.8785589994148184, -3.996423470997529, 0.0042050829583789116, 11.881734204858688, 2.1738112663383387])

    # PySR retracked30_speed_x0_1 on split 11 (rows in /home/dver/Documents/chemoeqmaster/chemoeqprimitive/data_retracked30, bins weighted equal): best hall-of-fame program by val score
    # score 0.025088 (val gain 0.025307 minus penalty), train gain 0.030189 bits/bin
    # 7 parameters, 149 syntax-tree nodes (chemoeq count)
    # equation (constants fitted on train): speed = 11.881734204858688 + (C + C + C + G + (C*G + C*G + C + C + C + C + C + G*G)/(G + G - (C + G)/(-1.876966042719094) + (C + G - 1.7675038965983951)/(-1.8785589994148184)))/(C - (G + (0.0042050829583789116*C + 2.1738112663383387)*(-G - 3.996423470997529)))


    def model(C, G, p):
        return p[5] + (3*C + G + (C*G + C*G + C + C + C + C + C + G*G)/(2*G + (C + G + p[0])/p[2] - (C + G)/p[1]))/(C - G - (-G + p[3])*(C*p[4] + p[6]))

    return model(C, G, p)


def split_12(C, G):
    """Split 12: the PySR's final equation, its code as written, with the constants fitted on this split's training bins."""
    p = np.array([-2.902853395678141, -7.5651123039231685, 14.626230839478124, 175.01518532643527, 2.363275692545663])

    # PySR retracked30_speed_x0_1 on split 12 (rows in /home/dver/Documents/chemoeqmaster/chemoeqprimitive/data_retracked30, bins weighted equal): best hall-of-fame program by val score
    # score 0.021668 (val gain 0.021813 minus penalty), train gain 0.027448 bits/bin
    # 5 parameters, 95 syntax-tree nodes (chemoeq count)
    # equation (constants fitted on train): speed = tanh((G*G - 1*175.01518532643527)*(-2.902853395678141)/(C - 7.565112303923168))*2.363275692545663 + 14.626230839478124 + (-C - C + C)/(-C - 7.565112303923168)


    def model(C, G, p):
        return p[2] + p[4]*np.tanh(p[0]*(G*G - p[3])/(C + p[1])) + (-C - C + C)/(-C + p[1])

    return model(C, G, p)


def split_13(C, G):
    """Split 13: the PySR's final equation, its code as written, with the constants fitted on this split's training bins."""
    p = np.array([-9.955977188195655, 0.4727528828048976, 0.7000164606461998, 0.8206667873541376, 15.70019548108896, 2.872309805095803e-06])

    # PySR retracked30_speed_x0_1 on split 13 (rows in /home/dver/Documents/chemoeqmaster/chemoeqprimitive/data_retracked30, bins weighted equal): best hall-of-fame program by val score
    # score 0.025867 (val gain 0.026006 minus penalty), train gain 0.019023 bits/bin
    # 6 parameters, 79 syntax-tree nodes (chemoeq count)
    # equation (constants fitted on train): speed = -(C*2.872309805095803e-6 - exp(0.7000164606461998 - G)) + 15.70019548108896 - 9.955977188195655*(0.4727528828048976 - C)/(0.8206667873541376 - C*C)


    def model(C, G, p):
        return -C*p[5] + p[0]*(-C + p[1])/(-C*C + p[3]) + p[4] + np.exp(-G + p[2])

    return model(C, G, p)


def split_14(C, G):
    """Split 14: the PySR's final equation, its code as written, with the constants fitted on this split's training bins."""
    p = np.array([-0.00999061458803859, 0.0016496016104644313, 0.5492213659657195, 162.97760315737062, 20.532291415205208, 439.8729844594694])

    # PySR retracked30_speed_x0_1 on split 14 (rows in /home/dver/Documents/chemoeqmaster/chemoeqprimitive/data_retracked30, bins weighted equal): best hall-of-fame program by val score
    # score 0.022800 (val gain 0.022946 minus penalty), train gain 0.028336 bits/bin
    # 6 parameters, 86 syntax-tree nodes (chemoeq count)
    # equation (constants fitted on train): speed = 0.549221365965719*log(C + 0.0016496016104644313) - log(C + 2*G**2 + 439.8729844594694*G + G/(G - 0.00999061458803859) + 162.97760315737062) + 20.532291415205207


    def model(C, G, p):
        return p[2]*np.log(C + p[1]) + p[4] - np.log(C + 2*G**2 + G*p[5] + G/(G + p[0]) + p[3])

    return model(C, G, p)


def split_15(C, G):
    """Split 15: the PySR's final equation, its code as written, with the constants fitted on this split's training bins."""
    p = np.array([-0.0004114068942238446, 0.455241973497845, 1.9020568969395935, 1.9037094282603164, 6.981449572086077, 6.9853401013346605, 6.985687715323345, 6.988279556197487])

    # PySR retracked30_speed_x0_1 on split 15 (rows in /home/dver/Documents/chemoeqmaster/chemoeqprimitive/data_retracked30, bins weighted equal): best hall-of-fame program by val score
    # score 0.030774 (val gain 0.030970 minus penalty), train gain 0.027715 bits/bin
    # 8 parameters, 116 syntax-tree nodes (chemoeq count)
    # equation (constants fitted on train): speed = (6.985340101334661 + (C + C/(-(-0.0004114068942238446)*C + G + 0.455241973497845) + G + G + G - (G - (G + G - 1*6.988279556197487)) - (G*(G - 1*6.988279556197487) - G))/(-C/6.981449572086077 + C + G*G + 1.9037094282603164 + 6.985687715323345))*1.9020568969395935


    def model(C, G, p):
        return p[2]*(p[5] + (C + C/(-C*p[0] + G + p[1]) - G*(G - p[7]) + 5*G - p[7])/(C - C/p[4] + G*G + p[3] + p[6]))

    return model(C, G, p)


def split_16(C, G):
    """Split 16: the PySR's final equation, its code as written, with the constants fitted on this split's training bins."""
    p = np.array([-1.3002656191842747, -18.50716863201292, -29.630389894483475, 15.007053969017042, 15.034809871109108, 16.398111259398192, 18.12671120974873])

    # PySR retracked30_speed_x0_1 on split 16 (rows in /home/dver/Documents/chemoeqmaster/chemoeqprimitive/data_retracked30, bins weighted equal): best hall-of-fame program by val score
    # score 0.030204 (val gain 0.030412 minus penalty), train gain 0.023741 bits/bin
    # 7 parameters, 138 syntax-tree nodes (chemoeq count)
    # equation (constants fitted on train): speed = G/((-18.50716863201292)*16.398111259398192) + tanh((C/(-29.630389894483475) + 18.12671120974873)*(C + C + G - 1*15.007053969017042)) + tanh(C - 1.3002656191842747) + tanh(C - 1*15.034809871109108) + 15.034809871109108


    def model(C, G, p):
        return G/(p[1]*p[5]) + p[4] + np.tanh((C/p[2] + p[6])*(2*C + G - p[3])) + np.tanh(C + p[0]) + np.tanh(C - p[4])

    return model(C, G, p)


def split_17(C, G):
    """Split 17: the PySR's final equation, its code as written, with the constants fitted on this split's training bins."""
    p = np.array([13.638088958762333, 16.345751031466005, 16.352762602625777, 2.9555665645201183, 3480.96403194748])

    # PySR retracked30_speed_x0_1 on split 17 (rows in /home/dver/Documents/chemoeqmaster/chemoeqprimitive/data_retracked30, bins weighted equal): best hall-of-fame program by val score
    # score 0.019289 (val gain 0.019512 minus penalty), train gain 0.029039 bits/bin
    # 5 parameters, 173 syntax-tree nodes (chemoeq count)
    # equation (constants fitted on train): speed = tanh((16.345751031466005 - C)*(G - (3480.96403194748 - G*G))) + tanh(C - 1*2.9555665645201183) + tanh(C - (16.352762602625777 - C)) + tanh(G*(-16.345751031466005*G*G*G + G) - (C - 1*3480.96403194748)) + 13.638088958762333


    def model(C, G, p):
        return p[0] + np.tanh((-C + p[1])*(G + G*G - p[4])) + np.tanh(C - p[3]) + np.tanh(2*C - p[2]) + np.tanh(-C + G*(-G**3*p[1] + G) + p[4])

    return model(C, G, p)


def split_18(C, G):
    """Split 18: the PySR's final equation, its code as written, with the constants fitted on this split's training bins."""
    p = np.array([-0.00044495343478037034, -0.001689245854278941, -0.07476713192807247, -1.149710202098151, -4.17467359412279e-06, -7.947825677100498e-05, 0.12623226447989275, 14.363537573910707])

    # PySR retracked30_speed_x0_1 on split 18 (rows in /home/dver/Documents/chemoeqmaster/chemoeqprimitive/data_retracked30, bins weighted equal): best hall-of-fame program by val score
    # score 0.035014 (val gain 0.035210 minus penalty), train gain 0.027520 bits/bin
    # 8 parameters, 116 syntax-tree nodes (chemoeq count)
    # equation (constants fitted on train): speed = -(-(G*(-0.001689245854278941) + exp(C*(-7.947825677100498e-5))) + exp(C*(-0.07476713192807247))/0.12623226447989275 - exp(C*(-0.00044495343478037034) - G - (G + G) - 1*(-1.149710202098151))) + exp((C + G)*(-4.17467359412279e-6)) + 14.363537573910707


    def model(C, G, p):
        return G*p[1] + p[7] + np.exp(C*p[5]) + np.exp(p[4]*(C + G)) + np.exp(C*p[0] - G - p[3] - (G + G)) - np.exp(C*p[2])/p[6]

    return model(C, G, p)


def split_19(C, G):
    """Split 19: the PySR's final equation, its code as written, with the constants fitted on this split's training bins."""
    p = np.array([-0.00021858020601783074, -0.0004632333313291977, -0.018005015125931934, -0.06239995773035747, -2.406957183841114, 0.05569134132373667, 0.16169714970489812, 0.9466069154003298, 15.586445666968391, 15.587050981395244])

    # PySR retracked30_speed_x0_1 on split 19 (rows in /home/dver/Documents/chemoeqmaster/chemoeqprimitive/data_retracked30, bins weighted equal): best hall-of-fame program by val score
    # score 0.027325 (val gain 0.027564 minus penalty), train gain 0.027392 bits/bin
    # 10 parameters, 139 syntax-tree nodes (chemoeq count)
    # equation (constants fitted on train): speed = (G*0.16169714970489812 - 2.406957183841114)*(-exp(C*(-0.0004632333313291977)) + exp(0.9466069154003298 + C*(-0.06239995773035747)) - 0.018005015125931934) + (exp((0.05569134132373667 - G)*G*15.587050981395244*C) - exp(-C + G))*exp(C*(-0.00021858020601783074)) + 15.586445666968391


    def model(C, G, p):
        return p[8] + (G*p[6] + p[4])*(p[2] - np.exp(C*p[1]) + np.exp(C*p[3] + p[7])) + (np.exp(C*G*p[9]*(-G + p[5])) - np.exp(-C + G))*np.exp(C*p[0])

    return model(C, G, p)


def split_20(C, G):
    """Split 20: the PySR's final equation, its code as written, with the constants fitted on this split's training bins."""
    p = np.array([-1.2079625785703032, 0.000292260742457638, 0.002579439940022631, 0.06651386941264496, 0.06687623028187141, 0.7806746693375924, 1.9217597714095522, 15.452332126604286])

    # PySR retracked30_speed_x0_1 on split 20 (rows in /home/dver/Documents/chemoeqmaster/chemoeqprimitive/data_retracked30, bins weighted equal): best hall-of-fame program by val score
    # score 0.028646 (val gain 0.028843 minus penalty), train gain 0.026737 bits/bin
    # 8 parameters, 117 syntax-tree nodes (chemoeq count)
    # equation (constants fitted on train): speed = C*exp(-C + G) - (G*0.002579439940022631 - exp(G - (G - 1*0.06651386941264496) - 0.7806746693375924*(G + (C + G)*0.000292260742457638) - 1*(-1.2079625785703032))) - exp(1.9217597714095522 - (C*0.06687623028187141 - G)) + 15.452332126604286


    def model(C, G, p):
        return C*np.exp(-C + G) - G*p[2] + p[7] + np.exp(-p[0] + p[3] - p[5]*(G + p[1]*(C + G))) - np.exp(-C*p[4] + G + p[6])

    return model(C, G, p)


def split_21(C, G):
    """Split 21: the PySR's final equation, its code as written, with the constants fitted on this split's training bins."""
    p = np.array([-0.0005257379320330875, -0.001499476842795259, -0.001534698949000667, -5.1289456660146024, 0.0032886431006645778, 0.003354040521432421, 2.410214637193075, 9.677707618191132])

    # PySR retracked30_speed_x0_1 on split 21 (rows in /home/dver/Documents/chemoeqmaster/chemoeqprimitive/data_retracked30, bins weighted equal): best hall-of-fame program by val score
    # score 0.028912 (val gain 0.029135 minus penalty), train gain 0.032137 bits/bin
    # 8 parameters, 143 syntax-tree nodes (chemoeq count)
    # equation (constants fitted on train): speed = (2.410214637193075 + G*(-0.0005257379320330875))*(exp(-G + (C*(-0.001534698949000667)*C + C)*0.0032886431006645778) + tanh(C - 1*9.677707618191132) - 1*(-5.1289456660146024)) + tanh((0.003354040521432421 - G)*(-0.001499476842795259)*C*C + C)


    def model(C, G, p):
        return (G*p[0] + p[6])*(-p[3] + np.exp(-G + p[4]*(C**2*p[2] + C)) + np.tanh(C - p[7])) + np.tanh(C**2*p[1]*(-G + p[5]) + C)

    return model(C, G, p)


def split_22(C, G):
    """Split 22: the PySR's final equation, its code as written, with the constants fitted on this split's training bins."""
    p = np.array([-0.17728467445751261, 15.335686936286683, 15.495208510908235, 23.931188271132196, 23.93327376527684, 7.243874010115373, 8.586088226155331])

    # PySR retracked30_speed_x0_1 on split 22 (rows in /home/dver/Documents/chemoeqmaster/chemoeqprimitive/data_retracked30, bins weighted equal): best hall-of-fame program by val score
    # score 0.029835 (val gain 0.030041 minus penalty), train gain 0.024813 bits/bin
    # 7 parameters, 136 syntax-tree nodes (chemoeq count)
    # equation (constants fitted on train): speed = tanh((-G*(-G + G*G) - (C*(-0.1772846744575126)/(G - 1*8.586088226155331) - 1*23.93327376527684) + 23.93327376527684)/(((C - 1*7.243874010115373)/23.931188271132196))) + tanh(C - G*G - (-G + G) - 1*15.335686936286683) + 15.495208510908235


    def model(C, G, p):
        return p[2] + np.tanh(p[3]*(-C*p[0]/(G - p[6]) - G*(-G + G*G) + 2*p[4])/(C - p[5])) - np.tanh(-C + G*G + p[1])

    return model(C, G, p)


def split_23(C, G):
    """Split 23: the PySR's final equation, its code as written, with the constants fitted on this split's training bins."""
    p = np.array([15.387830500368667, 16.419737276620886, 331.8823724326225, 331.88630863044733, 4.487615238201121, 4.488188823694326, 476.08574295180586])

    # PySR retracked30_speed_x0_1 on split 23 (rows in /home/dver/Documents/chemoeqmaster/chemoeqprimitive/data_retracked30, bins weighted equal): best hall-of-fame program by val score
    # score 0.024048 (val gain 0.024262 minus penalty), train gain 0.026558 bits/bin
    # 7 parameters, 144 syntax-tree nodes (chemoeq count)
    # equation (constants fitted on train): speed = -(tanh(G + 331.8823724326225/(G*331.88630863044733 - (C - G) + 4.488188823694326)) + tanh(-C + G*G + 16.419737276620886)) - tanh(476.08574295180586/(-C - G + 4.487615238201121)) + 15.387830500368667


    def model(C, G, p):
        return p[0] - np.tanh(p[6]/(-C - G + p[4])) - np.tanh(G + p[2]/(G*p[3] + p[5] - (C - G))) - np.tanh(-C + G*G + p[1])

    return model(C, G, p)


def split_24(C, G):
    """Split 24: the PySR's final equation, its code as written, with the constants fitted on this split's training bins."""
    p = np.array([1.2368314116690364, 1021.2509501046395, 1021.2509564882075, 14.918708833499894, 22.277459637054015, 7.43674575579083])

    # PySR retracked30_speed_x0_1 on split 24 (rows in /home/dver/Documents/chemoeqmaster/chemoeqprimitive/data_retracked30, bins weighted equal): best hall-of-fame program by val score
    # score 0.031229 (val gain 0.031478 minus penalty), train gain 0.029651 bits/bin
    # 6 parameters, 189 syntax-tree nodes (chemoeq count)
    # equation (constants fitted on train): speed = (tanh((1021.2509564882075 - (C + G))/(C*(G + G) + C - 1*22.277459637054015)) + tanh((G*G*G*(G + G) + 1021.2509501046395)/(C - G*G + G - 1*7.43674575579083)))*1.2368314116690364 + tanh(C + C - G*G*G*G + G + G) + 14.918708833499894


    def model(C, G, p):
        return p[0]*(np.tanh((p[2] - (C + G))/(C*(G + G) + C - p[4])) + np.tanh((G*G*G*(G + G) + p[1])/(C - G*G + G - p[5]))) + p[3] + np.tanh(C + C - G*G*G*G + G + G)

    return model(C, G, p)


def split_25(C, G):
    """Split 25: the PySR's final equation, its code as written, with the constants fitted on this split's training bins."""
    p = np.array([-5.959096405470459, -94.86398649430998, -94.8639865160935, 14.641455105377911, 31.260710612274558, 31.260741137452435, 31.26087915857016, 45.85634303318498])

    # PySR retracked30_speed_x0_1 on split 25 (rows in /home/dver/Documents/chemoeqmaster/chemoeqprimitive/data_retracked30, bins weighted equal): best hall-of-fame program by val score
    # score 0.026025 (val gain 0.026259 minus penalty), train gain 0.025435 bits/bin
    # 8 parameters, 154 syntax-tree nodes (chemoeq count)
    # equation (constants fitted on train): speed = tanh((C*(C + C) + C + C - 1*31.260741137452435)/(C/(-94.8639865160935) - G + 31.26087915857016)) + tanh(C - 5.959096405470459) + tanh(C + G*(C/(-94.86398649430998) - 1*45.85634303318498) - 1*31.260710612274558) + 14.641455105377911


    def model(C, G, p):
        return p[3] + np.tanh((C*(C + C) + 2*C - p[5])/(C/p[2] - G + p[6])) + np.tanh(C + p[0]) + np.tanh(C + G*(C/p[1] - p[7]) - p[4])

    return model(C, G, p)


def split_26(C, G):
    """Split 26: the PySR's final equation, its code as written, with the constants fitted on this split's training bins."""
    p = np.array([-60.431794173275236, 0.6199330077409132, 11.345736435405785, 18.278103572721502, 23.6233103119894, 51.01299434719998, 60.41590943168346])

    # PySR retracked30_speed_x0_1 on split 26 (rows in /home/dver/Documents/chemoeqmaster/chemoeqprimitive/data_retracked30, bins weighted equal): best hall-of-fame program by val score
    # score 0.027251 (val gain 0.027406 minus penalty), train gain 0.029781 bits/bin
    # 7 parameters, 85 syntax-tree nodes (chemoeq count)
    # equation (constants fitted on train): speed = 11.345736435405785*log(23.6233103119894*C + 60.41590943168346)/log(0.6199330077409132*C - G*(-G - 60.431794173275236) + 18.278103572721502*G + 51.012994347199978)


    def model(C, G, p):
        return p[2]*np.log(C*p[4] + p[6])/np.log(C*p[1] + G*p[3] - G*(-G + p[0]) + p[5])

    return model(C, G, p)


def split_27(C, G):
    """Split 27: the PySR's final equation, its code as written, with the constants fitted on this split's training bins."""
    p = np.array([-9.419980520508956, 1.9276985452693347, 11.936791679505625, 11.965969016519884, 15.018778904730512, 15.065767378721493, 15.166205543089225, 241.10502106615465, 241.1051794978159, 3.518410711029468, 450.5695682194211])

    # PySR retracked30_speed_x0_1 on split 27 (rows in /home/dver/Documents/chemoeqmaster/chemoeqprimitive/data_retracked30, bins weighted equal): best hall-of-fame program by val score
    # score 0.034392 (val gain 0.034631 minus penalty), train gain 0.031974 bits/bin
    # 11 parameters, 129 syntax-tree nodes (chemoeq count)
    # equation (constants fitted on train): speed = 15.166205543089225 - (G/450.5695682194211 + (3.518410711029468 - C/(C/241.10502106615465 + 1.9276985452693347))/(G*((G*(C + C)/241.1051794978159 + G)/(-9.419980520508956) + 15.065767378721493) + G/(G - 1*15.018778904730512) + (C + 11.965969016519884)/11.936791679505625))


    def model(C, G, p):
        return -G/p[10] + p[6] - (-C/(C/p[7] + p[1]) + p[9])/(G*(p[5] + (G + G*(C + C)/p[8])/p[0]) + G/(G - p[4]) + (C + p[3])/p[2])

    return model(C, G, p)


def split_28(C, G):
    """Split 28: the PySR's final equation, its code as written, with the constants fitted on this split's training bins."""
    p = np.array([-0.02316768581067881, -0.044453577014166475, -0.06559759547831805, 0.00031867763776306503, 1.2980026738594441, 1.6051077576232864e-06, 1.966288472812403, 14.6895570033299])

    # PySR retracked30_speed_x0_1 on split 28 (rows in /home/dver/Documents/chemoeqmaster/chemoeqprimitive/data_retracked30, bins weighted equal): best hall-of-fame program by val score
    # score 0.026309 (val gain 0.026520 minus penalty), train gain 0.029843 bits/bin
    # 8 parameters, 131 syntax-tree nodes (chemoeq count)
    # equation (constants fitted on train): speed = -1.6051077576232864e-6*C - (-exp(G*(-0.044453577014166475)) + exp(-G*G + G)) - (-exp(G*(-0.02316768581067881)) + exp(C*(-0.06559759547831805) + G + 1.966288472812403)) + exp(-0.00031867763776306503*C - G + 1.2980026738594441) + 14.6895570033299


    def model(C, G, p):
        return -C*p[5] + p[7] + np.exp(G*p[0]) + np.exp(G*p[1]) - np.exp(-G*G + G) - np.exp(C*p[2] + G + p[6]) + np.exp(-C*p[3] - G + p[4])

    return model(C, G, p)


def split_29(C, G):
    """Split 29: the PySR's final equation, its code as written, with the constants fitted on this split's training bins."""
    p = np.array([0.9999966533130249, 13.156490618721143, 14.156490609902981])

    # PySR retracked30_speed_x0_1 on split 29 (rows in /home/dver/Documents/chemoeqmaster/chemoeqprimitive/data_retracked30, bins weighted equal): best hall-of-fame program by val score
    # score 0.023578 (val gain 0.023775 minus penalty), train gain 0.025394 bits/bin
    # 3 parameters, 167 syntax-tree nodes (chemoeq count)
    # equation (constants fitted on train): speed = -C + C*0.9999966533130249 - G/(G*G + 14.156490609902981) + tanh((13.156490618721143 - C)/(G - 1*13.156490618721143)) + tanh(C + C/(14.156490609902981 - C)) + tanh(G - (G*G - (C + C) + 14.156490609902981)) + 14.156490609902981


    def model(C, G, p):
        return C*p[0] - C - G/(G*G + p[2]) + p[2] + np.tanh((-C + p[1])/(G - p[1])) + np.tanh(C + C/(-C + p[2])) + np.tanh(2*C - G*G + G - p[2])

    return model(C, G, p)


MODELS = {0: split_0, 1: split_1, 2: split_2, 3: split_3, 4: split_4, 5: split_5, 6: split_6, 7: split_7, 8: split_8, 9: split_9, 10: split_10, 11: split_11, 12: split_12, 13: split_13, 14: split_14, 15: split_15, 16: split_16, 17: split_17, 18: split_18, 19: split_19, 20: split_20, 21: split_21, 22: split_22, 23: split_23, 24: split_24, 25: split_25, 26: split_26, 27: split_27, 28: split_28, 29: split_29}
```
