## Supplemental file 1 for "Understanding chemotaxis through AI-guided equation discovery from quantitative experimental data": S27_pysr_speed_complexity_penalty_x10.py

```
"""S27 Table as Python: PySR equations for speed, complexity penalty ×10.

split_<r>(C, G) gives the predicted speed (µm/min) of split r (30 splits: 0-29); C is the concentration in nM, G the
gradient in nM/um, both NumPy arrays (or numbers). Each function holds the program exactly as it was written,
called with its fitted constants p.
"""
import math

import numpy as np


def split_0(C, G):
    """Split 0: the PySR's final equation, its code as written, with the constants fitted on this split's training bins."""
    p = np.array([-1.5639847923266426, -2.2691372439121205, 10.089079244298743, 15.393949595279226, 16.763008617104973, 268.08119386361864])

    # PySR retracked30_speed_x10 on split 0 (rows in /home/dver/Documents/chemoeqmaster/chemoeqprimitive/data_retracked30, bins weighted equal): best hall-of-fame program by val score
    # score 0.008714 (val gain 0.022714 minus penalty), train gain 0.023176 bits/bin
    # 6 parameters, 80 syntax-tree nodes (chemoeq count)
    # equation (constants fitted on train): speed = 15.393949595279226 - (-2.2691372439121205)*tanh((10.089079244298743 - G)*(-1.5639847923266426)*268.08119386361864/(-C - C + 16.763008617104973))


    def model(C, G, p):
        return -p[1]*np.tanh(p[0]*p[5]*(-G + p[2])/(-2*C + p[4])) + p[3]

    return model(C, G, p)


def split_1(C, G):
    """Split 1: the PySR's final equation, its code as written, with the constants fitted on this split's training bins."""
    p = np.array([0.0019006302771409872, 0.06299036630589776, 0.2355111500335721, 2.9757174064070493])

    # PySR retracked30_speed_x10 on split 1 (rows in /home/dver/Documents/chemoeqmaster/chemoeqprimitive/data_retracked30, bins weighted equal): best hall-of-fame program by val score
    # score 0.014266 (val gain 0.026966 minus penalty), train gain 0.019584 bits/bin
    # 4 parameters, 87 syntax-tree nodes (chemoeq count)
    # equation (constants fitted on train): speed = (tanh(C*0.06299036630589776 - G) + 2.9757174064070493)/0.2355111500335721 + tanh(-0.0019006302771409872*C*C + C)


    def model(C, G, p):
        return -np.tanh(C**2*p[0] - C) + (p[3] + np.tanh(C*p[1] - G))/p[2]

    return model(C, G, p)


def split_2(C, G):
    """Split 2: the PySR's final equation, its code as written, with the constants fitted on this split's training bins."""
    p = np.array([0.25069790676826637, 0.6733416809358875, 15.055191175075649, 3646.096500030725])

    # PySR retracked30_speed_x10 on split 2 (rows in /home/dver/Documents/chemoeqmaster/chemoeqprimitive/data_retracked30, bins weighted equal): best hall-of-fame program by val score
    # score 0.010039 (val gain 0.021439 minus penalty), train gain 0.025206 bits/bin
    # 4 parameters, 74 syntax-tree nodes (chemoeq count)
    # equation (constants fitted on train): speed = 15.055191175075649 + tanh(C/(G + 15.055191175075649) - (G + 0.6733416809358875))/(C/3646.096500030725 + 0.25069790676826637)


    def model(C, G, p):
        return p[2] - np.tanh(-C/(G + p[2]) + G + p[1])/(C/p[3] + p[0])

    return model(C, G, p)


def split_3(C, G):
    """Split 3: the PySR's final equation, its code as written, with the constants fitted on this split's training bins."""
    p = np.array([15.273026857703647, 2.74126040188923, 5.643582753631464, 656.5629246890439])

    # PySR retracked30_speed_x10 on split 3 (rows in /home/dver/Documents/chemoeqmaster/chemoeqprimitive/data_retracked30, bins weighted equal): best hall-of-fame program by val score
    # score 0.013080 (val gain 0.022380 minus penalty), train gain 0.021109 bits/bin
    # 4 parameters, 53 syntax-tree nodes (chemoeq count)
    # equation (constants fitted on train): speed = tanh(656.5629246890439/(C - 1*5.643582753631464))*2.74126040188923 + 15.273026857703647


    def model(C, G, p):
        return p[0] + p[1]*np.tanh(p[3]/(C - p[2]))

    return model(C, G, p)


def split_4(C, G):
    """Split 4: the PySR's final equation, its code as written, with the constants fitted on this split's training bins."""
    p = np.array([-8.575319163252168, 0.4377859368081614, 15.44724790030346])

    # PySR retracked30_speed_x10 on split 4 (rows in /home/dver/Documents/chemoeqmaster/chemoeqprimitive/data_retracked30, bins weighted equal): best hall-of-fame program by val score
    # score 0.009286 (val gain 0.017286 minus penalty), train gain 0.015996 bits/bin
    # 3 parameters, 50 syntax-tree nodes (chemoeq count)
    # equation (constants fitted on train): speed = 15.44724790030346 + tanh(C - 8.575319163252168)/(G + 0.4377859368081614)


    def model(C, G, p):
        return p[2] + np.tanh(C + p[0])/(G + p[1])

    return model(C, G, p)


def split_5(C, G):
    """Split 5: the PySR's final equation, its code as written, with the constants fitted on this split's training bins."""
    p = np.array([-3470.3433307363157, -5.262842024678494, 15.37910182036401, 16.272753329540357, 45.07519726959942])

    # PySR retracked30_speed_x10 on split 5 (rows in /home/dver/Documents/chemoeqmaster/chemoeqprimitive/data_retracked30, bins weighted equal): best hall-of-fame program by val score
    # score 0.005374 (val gain 0.019674 minus penalty), train gain 0.026028 bits/bin
    # 5 parameters, 93 syntax-tree nodes (chemoeq count)
    # equation (constants fitted on train): speed = -tanh((C - 3470.3433307363157)*(C - 1*16.272753329540357)) - tanh(G*(G + 45.07519726959942) - (C - 5.262842024678494)) + 15.37910182036401


    def model(C, G, p):
        return p[2] - np.tanh((C + p[0])*(C - p[3])) + np.tanh(C - G*(G + p[4]) + p[1])

    return model(C, G, p)


def split_6(C, G):
    """Split 6: the PySR's final equation, its code as written, with the constants fitted on this split's training bins."""
    p = np.array([-0.12989720410331804, -5.454178173736094, 19.025752869157436, 6.975406340750583])

    # PySR retracked30_speed_x10 on split 6 (rows in /home/dver/Documents/chemoeqmaster/chemoeqprimitive/data_retracked30, bins weighted equal): best hall-of-fame program by val score
    # score 0.013815 (val gain 0.022815 minus penalty), train gain 0.022066 bits/bin
    # 4 parameters, 50 syntax-tree nodes (chemoeq count)
    # equation (constants fitted on train): speed = -log(G + 6.975406340750583) + 19.025752869157436 - 5.4541781737360936*exp(-0.12989720410331804*C)


    def model(C, G, p):
        return p[1]*np.exp(C*p[0]) + p[2] - np.log(G + p[3])

    return model(C, G, p)


def split_7(C, G):
    """Split 7: the PySR's final equation, its code as written, with the constants fitted on this split's training bins."""
    p = np.array([-3.1027721941523972e-06, 0.9999999999618698, 11.138215495710687, 15.03325729508299, 9.535761201029695, 9.664905109916686])

    # PySR retracked30_speed_x10 on split 7 (rows in /home/dver/Documents/chemoeqmaster/chemoeqprimitive/data_retracked30, bins weighted equal): best hall-of-fame program by val score
    # score 0.006409 (val gain 0.022209 minus penalty), train gain 0.023972 bits/bin
    # 6 parameters, 98 syntax-tree nodes (chemoeq count)
    # equation (constants fitted on train): speed = (C - 1*0.9999999999618698)*(-3.102772194152397e-6) + tanh((9.535761201029695 - C)*(G - 1*11.138215495710687)) + tanh(C - 1*9.664905109916686) + 15.03325729508299


    def model(C, G, p):
        return p[0]*(C - p[1]) + p[3] + np.tanh((-C + p[4])*(G - p[2])) + np.tanh(C - p[5])

    return model(C, G, p)


def split_8(C, G):
    """Split 8: the PySR's final equation, its code as written, with the constants fitted on this split's training bins."""
    p = np.array([-1.6278556563707594, 0.0012995121111212308, 0.3616660726518847, 0.7123200763839188, 15.320435338921948])

    # PySR retracked30_speed_x10 on split 8 (rows in /home/dver/Documents/chemoeqmaster/chemoeqprimitive/data_retracked30, bins weighted equal): best hall-of-fame program by val score
    # score 0.016775 (val gain 0.027375 minus penalty), train gain 0.025886 bits/bin
    # 5 parameters, 56 syntax-tree nodes (chemoeq count)
    # equation (constants fitted on train): speed = (log(C + 0.3616660726518847) - 1.6278556563707594)/(0.0012995121111212308*C + G + 0.7123200763839188) + 15.320435338921948


    def model(C, G, p):
        return p[4] + (p[0] + np.log(C + p[2]))/(C*p[1] + G + p[3])

    return model(C, G, p)


def split_9(C, G):
    """Split 9: the PySR's final equation, its code as written, with the constants fitted on this split's training bins."""
    p = np.array([15.339059103000825])

    # PySR retracked30_speed_x10 on split 9 (rows in /home/dver/Documents/chemoeqmaster/chemoeqprimitive/data_retracked30, bins weighted equal): best hall-of-fame program by val score
    # score 0.012544 (val gain 0.022344 minus penalty), train gain 0.019191 bits/bin
    # 1 parameters, 88 syntax-tree nodes (chemoeq count)
    # equation (constants fitted on train): speed = tanh(C - G*G - 1*15.339059103000825) + tanh(-C*G + C + C - 1*15.339059103000825) + 15.339059103000825


    def model(C, G, p):
        return p[0] - np.tanh(-C + G*G + p[0]) - np.tanh(C*G - 2*C + p[0])

    return model(C, G, p)


def split_10(C, G):
    """Split 10: the PySR's final equation, its code as written, with the constants fitted on this split's training bins."""
    p = np.array([-0.002828122547389866, -0.6706663014191311, 2.713008439364689, 5.597913190545733])

    # PySR retracked30_speed_x10 on split 10 (rows in /home/dver/Documents/chemoeqmaster/chemoeqprimitive/data_retracked30, bins weighted equal): best hall-of-fame program by val score
    # score 0.010449 (val gain 0.020249 minus penalty), train gain 0.026297 bits/bin
    # 4 parameters, 58 syntax-tree nodes (chemoeq count)
    # equation (constants fitted on train): speed = exp(2.713008439364689 + (-C/(C*(-0.002828122547389866) - 1*5.597913190545733) - 0.6706663014191311)/(C + 2.713008439364689))


    def model(C, G, p):
        return np.exp(p[2] + (-C/(C*p[0] - p[3]) + p[1])/(C + p[2]))

    return model(C, G, p)


def split_11(C, G):
    """Split 11: the PySR's final equation, its code as written, with the constants fitted on this split's training bins."""
    p = np.array([0.33287333611288306, 1.7703678407218906, 5.043071570955038, 8194.108170944057])

    # PySR retracked30_speed_x10 on split 11 (rows in /home/dver/Documents/chemoeqmaster/chemoeqprimitive/data_retracked30, bins weighted equal): best hall-of-fame program by val score
    # score 0.008352 (val gain 0.021252 minus penalty), train gain 0.024883 bits/bin
    # 4 parameters, 89 syntax-tree nodes (chemoeq count)
    # equation (constants fitted on train): speed = (-(tanh((C*G + C)/8194.108170944057) - 1*5.043071570955038) + tanh(C/5.043071570955038 - 1*1.7703678407218906))/0.33287333611288306


    def model(C, G, p):
        return (p[2] - np.tanh((C*G + C)/p[3]) + np.tanh(C/p[2] - p[1]))/p[0]

    return model(C, G, p)


def split_12(C, G):
    """Split 12: the PySR's final equation, its code as written, with the constants fitted on this split's training bins."""
    p = np.array([-15.430871030687019, 1225.97602953943, 16.171989607886808, 6.242775894310842])

    # PySR retracked30_speed_x10 on split 12 (rows in /home/dver/Documents/chemoeqmaster/chemoeqprimitive/data_retracked30, bins weighted equal): best hall-of-fame program by val score
    # score 0.007767 (val gain 0.020967 minus penalty), train gain 0.025458 bits/bin
    # 4 parameters, 92 syntax-tree nodes (chemoeq count)
    # equation (constants fitted on train): speed = tanh((1225.97602953943 - C)/(C - 1*16.171989607886808)) + tanh(C - G*G - 1*6.242775894310842) - 1*(-15.430871030687019)


    def model(C, G, p):
        return -p[0] + np.tanh((-C + p[1])/(C - p[2])) - np.tanh(-C + G*G + p[3])

    return model(C, G, p)


def split_13(C, G):
    """Split 13: the PySR's final equation, its code as written, with the constants fitted on this split's training bins."""
    p = np.array([-5.06738020784395, -875.3080490153002, 14.963229756631355, 2.7629097335805755])

    # PySR retracked30_speed_x10 on split 13 (rows in /home/dver/Documents/chemoeqmaster/chemoeqprimitive/data_retracked30, bins weighted equal): best hall-of-fame program by val score
    # score 0.015948 (val gain 0.025248 minus penalty), train gain 0.019176 bits/bin
    # 4 parameters, 53 syntax-tree nodes (chemoeq count)
    # equation (constants fitted on train): speed = 14.963229756631355 - 2.7629097335805755*tanh(-875.3080490153002/(C - 5.06738020784395))


    def model(C, G, p):
        return p[2] - p[3]*np.tanh(p[1]/(C + p[0]))

    return model(C, G, p)


def split_14(C, G):
    """Split 14: the PySR's final equation, its code as written, with the constants fitted on this split's training bins."""
    p = np.array([-0.00032666326947684637, -0.056512482940924064, -0.2141639840475608, 0.5523041928066565, 15.630674294249571])

    # PySR retracked30_speed_x10 on split 14 (rows in /home/dver/Documents/chemoeqmaster/chemoeqprimitive/data_retracked30, bins weighted equal): best hall-of-fame program by val score
    # score 0.010398 (val gain 0.021498 minus penalty), train gain 0.027173 bits/bin
    # 5 parameters, 61 syntax-tree nodes (chemoeq count)
    # equation (constants fitted on train): speed = 15.630674294249571 + (-exp(C*(-0.056512482940924064))/0.5523041928066565 + exp(C*(-0.00032666326947684637)))/(G - 1*(-0.2141639840475608))


    def model(C, G, p):
        return p[4] + (np.exp(C*p[0]) - np.exp(C*p[1])/p[3])/(G - p[2])

    return model(C, G, p)


def split_15(C, G):
    """Split 15: the PySR's final equation, its code as written, with the constants fitted on this split's training bins."""
    p = np.array([-14.858592184947158, 2.8740513458665792e-06])

    # PySR retracked30_speed_x10 on split 15 (rows in /home/dver/Documents/chemoeqmaster/chemoeqprimitive/data_retracked30, bins weighted equal): best hall-of-fame program by val score
    # score 0.009017 (val gain 0.020217 minus penalty), train gain 0.020047 bits/bin
    # 2 parameters, 92 syntax-tree nodes (chemoeq count)
    # equation (constants fitted on train): speed = -(C*2.8740513458665792e-6 - 14.858592184947158) + tanh(C - 14.858592184947158) + tanh(-C*G/(G - 14.858592184947158) + C)


    def model(C, G, p):
        return -C*p[1] - p[0] + np.tanh(C + p[0]) - np.tanh(C*G/(G + p[0]) - C)

    return model(C, G, p)


def split_16(C, G):
    """Split 16: the PySR's final equation, its code as written, with the constants fitted on this split's training bins."""
    p = np.array([14.61631855611325, 15.396948477475698, 189.1318607919078])

    # PySR retracked30_speed_x10 on split 16 (rows in /home/dver/Documents/chemoeqmaster/chemoeqprimitive/data_retracked30, bins weighted equal): best hall-of-fame program by val score
    # score 0.014683 (val gain 0.027683 minus penalty), train gain 0.020876 bits/bin
    # 3 parameters, 100 syntax-tree nodes (chemoeq count)
    # equation (constants fitted on train): speed = tanh((189.1318607919078 - C/14.61631855611325)*(C + C - 1*14.61631855611325)) + tanh(C - (G*G + 14.61631855611325)) + 15.396948477475698


    def model(C, G, p):
        return p[1] + np.tanh((2*C - p[0])*(-C/p[0] + p[2])) - np.tanh(-C + G*G + p[0])

    return model(C, G, p)


def split_17(C, G):
    """Split 17: the PySR's final equation, its code as written, with the constants fitted on this split's training bins."""
    p = np.array([-0.6014370639026847, 0.05998400606474493, 0.10022767962218089, 0.22411872395738777, 0.4357743011714883, 0.6014370639026847, 10.816001420562817])

    # PySR retracked30_speed_x10 on split 17 (rows in /home/dver/Documents/chemoeqmaster/chemoeqprimitive/data_retracked30, bins weighted equal): best hall-of-fame program by val score
    # score 0.007022 (val gain 0.021422 minus penalty), train gain 0.029932 bits/bin
    # 7 parameters, 74 syntax-tree nodes (chemoeq count)
    # equation (constants fitted on train): speed = 0.6014370639026847*C/(0.05998400606474493*C + G + 0.4357743011714883) - 0.6014370639026847*log(0.2241187239573878*C + 0.1002276796221809) + 10.816001420562817


    def model(C, G, p):
        return C*p[5]/(C*p[1] + G + p[4]) + p[0]*np.log(C*p[3] + p[2]) + p[6]

    return model(C, G, p)


def split_18(C, G):
    """Split 18: the PySR's final equation, its code as written, with the constants fitted on this split's training bins."""
    p = np.array([1028.3465231423986, 15.051449614918972, 2.6221023758313167, 9.214610685993334])

    # PySR retracked30_speed_x10 on split 18 (rows in /home/dver/Documents/chemoeqmaster/chemoeqprimitive/data_retracked30, bins weighted equal): best hall-of-fame program by val score
    # score 0.019121 (val gain 0.028621 minus penalty), train gain 0.021422 bits/bin
    # 4 parameters, 55 syntax-tree nodes (chemoeq count)
    # equation (constants fitted on train): speed = 15.051449614918972 - 2.6221023758313167*tanh(1028.3465231423986/(9.214610685993334 - C))


    def model(C, G, p):
        return p[1] - p[2]*np.tanh(p[0]/(-C + p[3]))

    return model(C, G, p)


def split_19(C, G):
    """Split 19: the PySR's final equation, its code as written, with the constants fitted on this split's training bins."""
    p = np.array([0.00035245697179674395, 0.9249288398104395, 1.771691724019084, 13.366047169464236, 15.418097639797255])

    # PySR retracked30_speed_x10 on split 19 (rows in /home/dver/Documents/chemoeqmaster/chemoeqprimitive/data_retracked30, bins weighted equal): best hall-of-fame program by val score
    # score 0.011019 (val gain 0.022119 minus penalty), train gain 0.021313 bits/bin
    # 5 parameters, 61 syntax-tree nodes (chemoeq count)
    # equation (constants fitted on train): speed = exp(0.9249288398104395 - 0.00035245697179674395*C) - exp(1.771691724019084 - C/13.366047169464236) + 15.418097639797255


    def model(C, G, p):
        return p[4] + np.exp(-C*p[0] + p[1]) - np.exp(-C/p[3] + p[2])

    return model(C, G, p)


def split_20(C, G):
    """Split 20: the PySR's final equation, its code as written, with the constants fitted on this split's training bins."""
    p = np.array([-1.2004464120529657, -2.207729208023781, 0.09961452083559334, 0.13798560146421884, 0.3331132429791286, 0.3961857803479829, 4.854388351285981])

    # PySR retracked30_speed_x10 on split 20 (rows in /home/dver/Documents/chemoeqmaster/chemoeqprimitive/data_retracked30, bins weighted equal): best hall-of-fame program by val score
    # score 0.010721 (val gain 0.028721 minus penalty), train gain 0.027319 bits/bin
    # 7 parameters, 110 syntax-tree nodes (chemoeq count)
    # equation (constants fitted on train): speed = (C/(-C + (-C - C + C/0.3961857803479829 - C/(-C - (C + C) + (C + G)/0.3331132429791286 + 4.854388351285981) + G*G - 1*(-2.207729208023781))/0.13798560146421884) - 1*(-1.2004464120529657))/0.09961452083559334


    def model(C, G, p):
        return (C/(-C + (-2*C - C/(-C + p[6] - (C + C) + (C + G)/p[4]) + C/p[5] + G*G - p[1])/p[3]) - p[0])/p[2]

    return model(C, G, p)


def split_21(C, G):
    """Split 21: the PySR's final equation, its code as written, with the constants fitted on this split's training bins."""
    p = np.array([0.1335004852559381, 12.408396933923953, 7.17472516175082, 7.705294302165862, 97.17272892912678])

    # PySR retracked30_speed_x10 on split 21 (rows in /home/dver/Documents/chemoeqmaster/chemoeqprimitive/data_retracked30, bins weighted equal): best hall-of-fame program by val score
    # score 0.017933 (val gain 0.031233 minus penalty), train gain 0.029240 bits/bin
    # 5 parameters, 83 syntax-tree nodes (chemoeq count)
    # equation (constants fitted on train): speed = (12.40839693392395*C + 97.17272892912677)*log(C + 7.17472516175082)/((C + 12.40839693392395*G + 7.705294302165862)*log(0.1335004852559381*C + 7.705294302165862))


    def model(C, G, p):
        return (C*p[1] + p[4])*np.log(C + p[2])/((C + G*p[1] + p[3])*np.log(C*p[0] + p[3]))

    return model(C, G, p)


def split_22(C, G):
    """Split 22: the PySR's final equation, its code as written, with the constants fitted on this split's training bins."""
    p = np.array([13.134941373002295, 21.598049038553988, 36.64063964808541, 6.861278339367697, 7.519989349170095])

    # PySR retracked30_speed_x10 on split 22 (rows in /home/dver/Documents/chemoeqmaster/chemoeqprimitive/data_retracked30, bins weighted equal): best hall-of-fame program by val score
    # score 0.016895 (val gain 0.028095 minus penalty), train gain 0.022989 bits/bin
    # 5 parameters, 62 syntax-tree nodes (chemoeq count)
    # equation (constants fitted on train): speed = C/(C*C/(21.59804903855399*(C/7.519989349170095 + 36.64063964808541)) + G*G + 6.861278339367697) + 13.134941373002295


    def model(C, G, p):
        return C/(C**2/(p[1]*(C/p[4] + p[2])) + G*G + p[3]) + p[0]

    return model(C, G, p)


def split_23(C, G):
    """Split 23: the PySR's final equation, its code as written, with the constants fitted on this split's training bins."""
    p = np.array([-0.6630991877180088, 0.0004462293810593, 0.29436520242239067, 10.850414203167965, 3.4549358086748962])

    # PySR retracked30_speed_x10 on split 23 (rows in /home/dver/Documents/chemoeqmaster/chemoeqprimitive/data_retracked30, bins weighted equal): best hall-of-fame program by val score
    # score 0.015052 (val gain 0.025952 minus penalty), train gain 0.025496 bits/bin
    # 5 parameters, 59 syntax-tree nodes (chemoeq count)
    # equation (constants fitted on train): speed = (3.4549358086748962 + (C + C/(C*0.0004462293810593 + G - 1*(-0.6630991877180088)))/(C + 10.850414203167965))/0.29436520242239067


    def model(C, G, p):
        return (p[4] + (C + C/(C*p[1] + G - p[0]))/(C + p[3]))/p[2]

    return model(C, G, p)


def split_24(C, G):
    """Split 24: the PySR's final equation, its code as written, with the constants fitted on this split's training bins."""
    p = np.array([-14.871667072465312, -15.088500672183438, -6.432639470688831, 0.0013687982058861751, 0.12752420153960375, 4.301258007915182])

    # PySR retracked30_speed_x10 on split 24 (rows in /home/dver/Documents/chemoeqmaster/chemoeqprimitive/data_retracked30, bins weighted equal): best hall-of-fame program by val score
    # score 0.014082 (val gain 0.028782 minus penalty), train gain 0.025363 bits/bin
    # 6 parameters, 87 syntax-tree nodes (chemoeq count)
    # equation (constants fitted on train): speed = -1*(-14.871667072465312) + tanh(G - (G - (G - 0.12752420153960375*(C - 6.432639470688831))))*(-15.088500672183438)/(G - ((-C + G)*0.0013687982058861751 - 1*4.301258007915182))


    def model(C, G, p):
        return -p[0] + p[1]*np.tanh(G - p[4]*(C + p[2]))/(G - p[3]*(-C + G) + p[5])

    return model(C, G, p)


def split_25(C, G):
    """Split 25: the PySR's final equation, its code as written, with the constants fitted on this split's training bins."""
    p = np.array([-8.119151527200534, 13.121163252602651, 21.281055713403042, 4.434708865797073, 7.542543261253764])

    # PySR retracked30_speed_x10 on split 25 (rows in /home/dver/Documents/chemoeqmaster/chemoeqprimitive/data_retracked30, bins weighted equal): best hall-of-fame program by val score
    # score 0.015543 (val gain 0.026243 minus penalty), train gain 0.024174 bits/bin
    # 5 parameters, 57 syntax-tree nodes (chemoeq count)
    # equation (constants fitted on train): speed = 7.542543261253764*log(C + 4.434708865797073) - 8.1191515272005351*log(C + 13.121163252602651) + 21.281055713403042


    def model(C, G, p):
        return p[0]*np.log(C + p[1]) + p[2] + p[4]*np.log(C + p[3])

    return model(C, G, p)


def split_26(C, G):
    """Split 26: the PySR's final equation, its code as written, with the constants fitted on this split's training bins."""
    p = np.array([-3.9418413946005373, 15.803419864429838])

    # PySR retracked30_speed_x10 on split 26 (rows in /home/dver/Documents/chemoeqmaster/chemoeqprimitive/data_retracked30, bins weighted equal): best hall-of-fame program by val score
    # score 0.010005 (val gain 0.019205 minus penalty), train gain 0.021673 bits/bin
    # 2 parameters, 72 syntax-tree nodes (chemoeq count)
    # equation (constants fitted on train): speed = 15.803419864429838 + (C + C - G*(G + G)*(G + G) - 1*15.803419864429838)/(C + G*(C + G*G) - 1*(-3.9418413946005373))


    def model(C, G, p):
        return p[1] + (2*C - G*(G + G)*(G + G) - p[1])/(C + G*(C + G*G) - p[0])

    return model(C, G, p)


def split_27(C, G):
    """Split 27: the PySR's final equation, its code as written, with the constants fitted on this split's training bins."""
    p = np.array([-31.584475495717875, 13.190436827420974, 14.418431710646086, 15.840546154647283])

    # PySR retracked30_speed_x10 on split 27 (rows in /home/dver/Documents/chemoeqmaster/chemoeqprimitive/data_retracked30, bins weighted equal): best hall-of-fame program by val score
    # score 0.012511 (val gain 0.032311 minus penalty), train gain 0.028236 bits/bin
    # 4 parameters, 158 syntax-tree nodes (chemoeq count)
    # equation (constants fitted on train): speed = tanh(C/(13.190436827420974 - G)) + tanh(C - 1*13.190436827420974) + tanh(C/(C/(-31.584475495717875) + G + 15.840546154647283) - 14.418431710646086*G) + tanh(C + C - 1*13.190436827420974) + 14.418431710646086


    def model(C, G, p):
        return p[2] + np.tanh(C/(-G + p[1])) + np.tanh(C - p[1]) + np.tanh(2*C - p[1]) + np.tanh(C/(C/p[0] + G + p[3]) - G*p[2])

    return model(C, G, p)


def split_28(C, G):
    """Split 28: the PySR's final equation, its code as written, with the constants fitted on this split's training bins."""
    p = np.array([0.00012919043200433332, 0.00044511005131422937, 0.42202566824072263, 11.11252449769701, 2.589787998791035])

    # PySR retracked30_speed_x10 on split 28 (rows in /home/dver/Documents/chemoeqmaster/chemoeqprimitive/data_retracked30, bins weighted equal): best hall-of-fame program by val score
    # score 0.011295 (val gain 0.023495 minus penalty), train gain 0.025335 bits/bin
    # 5 parameters, 72 syntax-tree nodes (chemoeq count)
    # equation (constants fitted on train): speed = 11.11252449769701 + (C*C*0.00044511005131422937 + C + C + C)/(C*0.00012919043200433332*C + C*0.42202566824072263 + G*G + 2.589787998791035)


    def model(C, G, p):
        return p[3] + (C**2*p[1] + 3*C)/(C**2*p[0] + C*p[2] + G*G + p[4])

    return model(C, G, p)


def split_29(C, G):
    """Split 29: the PySR's final equation, its code as written, with the constants fitted on this split's training bins."""
    p = np.array([-2.678188732276631, -4.844336190307943, -5.133906816025859, -5.237414878117685])

    # PySR retracked30_speed_x10 on split 29 (rows in /home/dver/Documents/chemoeqmaster/chemoeqprimitive/data_retracked30, bins weighted equal): best hall-of-fame program by val score
    # score 0.008749 (val gain 0.018249 minus penalty), train gain 0.019347 bits/bin
    # 4 parameters, 55 syntax-tree nodes (chemoeq count)
    # equation (constants fitted on train): speed = exp(-1*(-2.678188732276631) + (C - 5.237414878117685)/((-C - 4.844336190307943)*(-G - 5.133906816025859)))


    def model(C, G, p):
        return np.exp(-p[0] + (C + p[3])/((-C + p[1])*(-G + p[2])))

    return model(C, G, p)


MODELS = {0: split_0, 1: split_1, 2: split_2, 3: split_3, 4: split_4, 5: split_5, 6: split_6, 7: split_7, 8: split_8, 9: split_9, 10: split_10, 11: split_11, 12: split_12, 13: split_13, 14: split_14, 15: split_15, 16: split_16, 17: split_17, 18: split_18, 19: split_19, 20: split_20, 21: split_21, 22: split_22, 23: split_23, 24: split_24, 25: split_25, 26: split_26, 27: split_27, 28: split_28, 29: split_29}
```
