## Supplemental file 1 for "Understanding chemotaxis through AI-guided equation discovery from quantitative experimental data": S28_pysr_speed_complexity_penalty_x20.py

```
"""S28 Table as Python: PySR equations for speed, complexity penalty ×20.

split_<r>(C, G) gives the predicted speed (µm/min) of split r (30 splits: 0-29); C is the concentration in nM, G the
gradient in nM/um, both NumPy arrays (or numbers). Each function holds the program exactly as it was written,
called with its fitted constants p.
"""
import math

import numpy as np


def split_0(C, G):
    """Split 0: the PySR's final equation, its code as written, with the constants fitted on this split's training bins."""
    p = np.array([-34.89256340768555, 11.106139534070492, 28.903354377107693])

    # PySR retracked30_speed_x20 on split 0 (rows in /home/dver/Documents/chemoeqmaster/chemoeqprimitive/data_retracked30, bins weighted equal): best hall-of-fame program by val score
    # score 0.004826 (val gain 0.022826 minus penalty), train gain 0.023784 bits/bin
    # 3 parameters, 60 syntax-tree nodes (chemoeq count)
    # equation (constants fitted on train): speed = -log(C + G**2 + 11.106139534070492) + 28.903354377107693 - 34.89256340768555/log(2*C + 11.106139534070492)


    def model(C, G, p):
        return p[0]/np.log(2*C + p[1]) + p[2] - np.log(C + G**2 + p[1])

    return model(C, G, p)


def split_1(C, G):
    """Split 1: the PySR's final equation, its code as written, with the constants fitted on this split's training bins."""
    p = np.array([-1.5070340695179618, 0.052237921606415515, 121.7070642900885, 20.489010805518465])

    # PySR retracked30_speed_x20 on split 1 (rows in /home/dver/Documents/chemoeqmaster/chemoeqprimitive/data_retracked30, bins weighted equal): best hall-of-fame program by val score
    # score 0.007613 (val gain 0.028013 minus penalty), train gain 0.020381 bits/bin
    # 4 parameters, 62 syntax-tree nodes (chemoeq count)
    # equation (constants fitted on train): speed = (tanh(0.052237921606415512*C) - 1.5070340695179618)*log(C + 121.7070642900885) + 20.489010805518465


    def model(C, G, p):
        return p[3] + (p[0] + np.tanh(C*p[1]))*np.log(C + p[2])

    return model(C, G, p)


def split_2(C, G):
    """Split 2: the PySR's final equation, its code as written, with the constants fitted on this split's training bins."""
    p = np.array([-1.5757435086350249, 0.08574212623041569, 21.135692191638565, 73.41148566752068])

    # PySR retracked30_speed_x20 on split 2 (rows in /home/dver/Documents/chemoeqmaster/chemoeqprimitive/data_retracked30, bins weighted equal): best hall-of-fame program by val score
    # score 0.000562 (val gain 0.018562 minus penalty), train gain 0.024839 bits/bin
    # 4 parameters, 50 syntax-tree nodes (chemoeq count)
    # equation (constants fitted on train): speed = log(C + 0.08574212623041569) - 1.57574350863502*log(C + 73.41148566752068) + 21.135692191638565


    def model(C, G, p):
        return p[0]*np.log(C + p[3]) + p[2] + np.log(C + p[1])

    return model(C, G, p)


def split_3(C, G):
    """Split 3: the PySR's final equation, its code as written, with the constants fitted on this split's training bins."""
    p = np.array([1.5986979495611537, 16.43408666875138])

    # PySR retracked30_speed_x20 on split 3 (rows in /home/dver/Documents/chemoeqmaster/chemoeqprimitive/data_retracked30, bins weighted equal): best hall-of-fame program by val score
    # score -0.001122 (val gain 0.008678 minus penalty), train gain 0.007394 bits/bin
    # 2 parameters, 29 syntax-tree nodes (chemoeq count)
    # equation (constants fitted on train): speed = 16.43408666875138 - exp(1.5986979495611537 - C)


    def model(C, G, p):
        return p[1] - np.exp(-C + p[0])

    return model(C, G, p)


def split_4(C, G):
    """Split 4: the PySR's final equation, its code as written, with the constants fitted on this split's training bins."""
    p = np.array([-0.42590193357536477, -10.16435323868631, -15.39069934177723])

    # PySR retracked30_speed_x20 on split 4 (rows in /home/dver/Documents/chemoeqmaster/chemoeqprimitive/data_retracked30, bins weighted equal): best hall-of-fame program by val score
    # score -0.000178 (val gain 0.016222 minus penalty), train gain 0.015491 bits/bin
    # 3 parameters, 52 syntax-tree nodes (chemoeq count)
    # equation (constants fitted on train): speed = -1*(-15.39069934177723) + tanh(C - 10.16435323868631)/(G - 1*(-0.42590193357536477))


    def model(C, G, p):
        return -p[2] + np.tanh(C + p[1])/(G - p[0])

    return model(C, G, p)


def split_5(C, G):
    """Split 5: the PySR's final equation, its code as written, with the constants fitted on this split's training bins."""
    p = np.array([-1371.7723967167249, -8.446822407399491, 16.092963300381328])

    # PySR retracked30_speed_x20 on split 5 (rows in /home/dver/Documents/chemoeqmaster/chemoeqprimitive/data_retracked30, bins weighted equal): best hall-of-fame program by val score
    # score -0.002048 (val gain 0.013952 minus penalty), train gain 0.016352 bits/bin
    # 3 parameters, 50 syntax-tree nodes (chemoeq count)
    # equation (constants fitted on train): speed = 16.092963300381328 - tanh((C - 1371.7723967167249)/(C - 8.446822407399491))


    def model(C, G, p):
        return p[2] - np.tanh((C + p[0])/(C + p[1]))

    return model(C, G, p)


def split_6(C, G):
    """Split 6: the PySR's final equation, its code as written, with the constants fitted on this split's training bins."""
    p = np.array([-15.6835135411517, 1.6636907839560169])

    # PySR retracked30_speed_x20 on split 6 (rows in /home/dver/Documents/chemoeqmaster/chemoeqprimitive/data_retracked30, bins weighted equal): best hall-of-fame program by val score
    # score 0.000243 (val gain 0.014243 minus penalty), train gain 0.013993 bits/bin
    # 2 parameters, 50 syntax-tree nodes (chemoeq count)
    # equation (constants fitted on train): speed = -exp(1.663690783956017 - C) + exp(-G*G + G) - 1*(-15.6835135411517)


    def model(C, G, p):
        return -p[0] - np.exp(-C + p[1]) + np.exp(-G*G + G)

    return model(C, G, p)


def split_7(C, G):
    """Split 7: the PySR's final equation, its code as written, with the constants fitted on this split's training bins."""
    p = np.array([-1059.4361067264974, 15.833017722731618, 5.766843752768736])

    # PySR retracked30_speed_x20 on split 7 (rows in /home/dver/Documents/chemoeqmaster/chemoeqprimitive/data_retracked30, bins weighted equal): best hall-of-fame program by val score
    # score -0.001821 (val gain 0.013379 minus penalty), train gain 0.014371 bits/bin
    # 3 parameters, 46 syntax-tree nodes (chemoeq count)
    # equation (constants fitted on train): speed = 15.833017722731618 - tanh(-1059.4361067264974/(C - 1*5.766843752768736))


    def model(C, G, p):
        return p[1] - np.tanh(p[0]/(C - p[2]))

    return model(C, G, p)


def split_8(C, G):
    """Split 8: the PySR's final equation, its code as written, with the constants fitted on this split's training bins."""
    p = np.array([-5.247950944032976, 13.88977750808943])

    # PySR retracked30_speed_x20 on split 8 (rows in /home/dver/Documents/chemoeqmaster/chemoeqprimitive/data_retracked30, bins weighted equal): best hall-of-fame program by val score
    # score 0.005134 (val gain 0.018334 minus penalty), train gain 0.014767 bits/bin
    # 2 parameters, 46 syntax-tree nodes (chemoeq count)
    # equation (constants fitted on train): speed = (C + C + C)/(C + G*G*G - 1*(-5.247950944032976)) + 13.88977750808943


    def model(C, G, p):
        return p[1] + (C + C + C)/(C + G*G*G - p[0])

    return model(C, G, p)


def split_9(C, G):
    """Split 9: the PySR's final equation, its code as written, with the constants fitted on this split's training bins."""
    p = np.array([-4.956690709875666, 1.6155041431885517, 11.324774813332061, 415.51019702311277])

    # PySR retracked30_speed_x20 on split 9 (rows in /home/dver/Documents/chemoeqmaster/chemoeqprimitive/data_retracked30, bins weighted equal): best hall-of-fame program by val score
    # score 0.009955 (val gain 0.029955 minus penalty), train gain 0.027860 bits/bin
    # 4 parameters, 60 syntax-tree nodes (chemoeq count)
    # equation (constants fitted on train): speed = 11.324774813332061 + log(C**2 + 1.6155041431885517)/(log(C + G**3 + 415.51019702311277) - 4.956690709875666)


    def model(C, G, p):
        return p[2] + np.log(C**2 + p[1])/(p[0] + np.log(C + G**3 + p[3]))

    return model(C, G, p)


def split_10(C, G):
    """Split 10: the PySR's final equation, its code as written, with the constants fitted on this split's training bins."""
    p = np.array([1.2445053195436182, 13.282870671643337, 2.0001638484976696])

    # PySR retracked30_speed_x20 on split 10 (rows in /home/dver/Documents/chemoeqmaster/chemoeqprimitive/data_retracked30, bins weighted equal): best hall-of-fame program by val score
    # score 0.001996 (val gain 0.019196 minus penalty), train gain 0.025710 bits/bin
    # 3 parameters, 56 syntax-tree nodes (chemoeq count)
    # equation (constants fitted on train): speed = C/(C - C/(C - (C + C)/2.0001638484976696 + 1.2445053195436182) + 2.0001638484976696) + 13.282870671643337


    def model(C, G, p):
        return C/(C - C/(C + p[0] - (C + C)/p[2]) + p[2]) + p[1]

    return model(C, G, p)


def split_11(C, G):
    """Split 11: the PySR's final equation, its code as written, with the constants fitted on this split's training bins."""
    p = np.array([18.985841338016442, 7.3180817984719075])

    # PySR retracked30_speed_x20 on split 11 (rows in /home/dver/Documents/chemoeqmaster/chemoeqprimitive/data_retracked30, bins weighted equal): best hall-of-fame program by val score
    # score -0.002615 (val gain 0.006785 minus penalty), train gain 0.009485 bits/bin
    # 2 parameters, 27 syntax-tree nodes (chemoeq count)
    # equation (constants fitted on train): speed = 18.985841338016442 - log(G + 7.3180817984719075)


    def model(C, G, p):
        return p[0] - np.log(G + p[1])

    return model(C, G, p)


def split_12(C, G):
    """Split 12: the PySR's final equation, its code as written, with the constants fitted on this split's training bins."""
    p = np.array([1.5775392666762948, 15.726575115721237])

    # PySR retracked30_speed_x20 on split 12 (rows in /home/dver/Documents/chemoeqmaster/chemoeqprimitive/data_retracked30, bins weighted equal): best hall-of-fame program by val score
    # score -0.000069 (val gain 0.013531 minus penalty), train gain 0.013885 bits/bin
    # 2 parameters, 48 syntax-tree nodes (chemoeq count)
    # equation (constants fitted on train): speed = -exp(1.5775392666762948 - C) + exp(-G*G + G) + 15.726575115721237


    def model(C, G, p):
        return p[1] - np.exp(-C + p[0]) + np.exp(-G*G + G)

    return model(C, G, p)


def split_13(C, G):
    """Split 13: the PySR's final equation, its code as written, with the constants fitted on this split's training bins."""
    p = np.array([-15.082037325673431, -7.3887537208264416, 22.811039116627548])

    # PySR retracked30_speed_x20 on split 13 (rows in /home/dver/Documents/chemoeqmaster/chemoeqprimitive/data_retracked30, bins weighted equal): best hall-of-fame program by val score
    # score 0.003583 (val gain 0.018783 minus penalty), train gain 0.014533 bits/bin
    # 3 parameters, 46 syntax-tree nodes (chemoeq count)
    # equation (constants fitted on train): speed = -1*(-15.082037325673431) + (C + C - (22.811039116627548 - C))/(C - (-C*G - 7.388753720826442))


    def model(C, G, p):
        return -p[0] + (3*C - p[2])/(C*G + C - p[1])

    return model(C, G, p)


def split_14(C, G):
    """Split 14: the PySR's final equation, its code as written, with the constants fitted on this split's training bins."""
    p = np.array([0.003750462735814545, 16.382861757664845])

    # PySR retracked30_speed_x20 on split 14 (rows in /home/dver/Documents/chemoeqmaster/chemoeqprimitive/data_retracked30, bins weighted equal): best hall-of-fame program by val score
    # score -0.002910 (val gain 0.005890 minus penalty), train gain 0.004750 bits/bin
    # 2 parameters, 24 syntax-tree nodes (chemoeq count)
    # equation (constants fitted on train): speed = 16.382861757664845 - 0.003750462735814545*G


    def model(C, G, p):
        return -G*p[0] + p[1]

    return model(C, G, p)


def split_15(C, G):
    """Split 15: the PySR's final equation, its code as written, with the constants fitted on this split's training bins."""
    p = np.array([13.875760861907846, 19.24236106557136])

    # PySR retracked30_speed_x20 on split 15 (rows in /home/dver/Documents/chemoeqmaster/chemoeqprimitive/data_retracked30, bins weighted equal): best hall-of-fame program by val score
    # score 0.000665 (val gain 0.010065 minus penalty), train gain 0.007540 bits/bin
    # 2 parameters, 27 syntax-tree nodes (chemoeq count)
    # equation (constants fitted on train): speed = 19.24236106557136 - log(G + 13.875760861907846)


    def model(C, G, p):
        return p[1] - np.log(G + p[0])

    return model(C, G, p)


def split_16(C, G):
    """Split 16: the PySR's final equation, its code as written, with the constants fitted on this split's training bins."""
    p = np.array([-10.881432749951058, -15.934282889899231])

    # PySR retracked30_speed_x20 on split 16 (rows in /home/dver/Documents/chemoeqmaster/chemoeqprimitive/data_retracked30, bins weighted equal): best hall-of-fame program by val score
    # score 0.000469 (val gain 0.015669 minus penalty), train gain 0.013816 bits/bin
    # 2 parameters, 56 syntax-tree nodes (chemoeq count)
    # equation (constants fitted on train): speed = tanh(C - (C - 10.881432749951058)*(G - 10.881432749951058)) - 1*(-15.934282889899231)


    def model(C, G, p):
        return -p[1] + np.tanh(C - (C + p[0])*(G + p[0]))

    return model(C, G, p)


def split_17(C, G):
    """Split 17: the PySR's final equation, its code as written, with the constants fitted on this split's training bins."""
    p = np.array([-2.6559699225847107, 2.0512640409532756, 22.084408348606452, 59.92559347463218])

    # PySR retracked30_speed_x20 on split 17 (rows in /home/dver/Documents/chemoeqmaster/chemoeqprimitive/data_retracked30, bins weighted equal): best hall-of-fame program by val score
    # score -0.000106 (val gain 0.018494 minus penalty), train gain 0.026648 bits/bin
    # 4 parameters, 53 syntax-tree nodes (chemoeq count)
    # equation (constants fitted on train): speed = -2.6559699225847107*log(C + 59.92559347463218) + log(C**2 + 2.0512640409532756) + 22.08440834860645


    def model(C, G, p):
        return p[0]*np.log(C + p[3]) + p[2] + np.log(C**2 + p[1])

    return model(C, G, p)


def split_18(C, G):
    """Split 18: the PySR's final equation, its code as written, with the constants fitted on this split's training bins."""
    p = np.array([0.35567263470145527, 15.257303158190874, 15.623168713113913, 37.709087670056014, 7.589005262627925])

    # PySR retracked30_speed_x20 on split 18 (rows in /home/dver/Documents/chemoeqmaster/chemoeqprimitive/data_retracked30, bins weighted equal): best hall-of-fame program by val score
    # score 0.006413 (val gain 0.028413 minus penalty), train gain 0.020842 bits/bin
    # 5 parameters, 60 syntax-tree nodes (chemoeq count)
    # equation (constants fitted on train): speed = tanh(37.709087670056014/(((C - 1*7.589005262627925)/15.623168713113913)))/0.3556726347014553 + 15.257303158190874


    def model(C, G, p):
        return p[1] + np.tanh(p[2]*p[3]/(C - p[4]))/p[0]

    return model(C, G, p)


def split_19(C, G):
    """Split 19: the PySR's final equation, its code as written, with the constants fitted on this split's training bins."""
    p = np.array([15.891293804905684, 17.946423558203406])

    # PySR retracked30_speed_x20 on split 19 (rows in /home/dver/Documents/chemoeqmaster/chemoeqprimitive/data_retracked30, bins weighted equal): best hall-of-fame program by val score
    # score -0.000452 (val gain 0.015548 minus penalty), train gain 0.012050 bits/bin
    # 2 parameters, 60 syntax-tree nodes (chemoeq count)
    # equation (constants fitted on train): speed = tanh(C + C - G*G*G*G - 1*17.946423558203406) + 15.891293804905684


    def model(C, G, p):
        return p[0] - np.tanh(-2*C + G*G*G*G + p[1])

    return model(C, G, p)


def split_20(C, G):
    """Split 20: the PySR's final equation, its code as written, with the constants fitted on this split's training bins."""
    p = np.array([13.879367593821259, 4.097891598777781])

    # PySR retracked30_speed_x20 on split 20 (rows in /home/dver/Documents/chemoeqmaster/chemoeqprimitive/data_retracked30, bins weighted equal): best hall-of-fame program by val score
    # score 0.002148 (val gain 0.015348 minus penalty), train gain 0.014924 bits/bin
    # 2 parameters, 46 syntax-tree nodes (chemoeq count)
    # equation (constants fitted on train): speed = (C + C + C)/(C + G*G*G + 4.097891598777781) + 13.879367593821259


    def model(C, G, p):
        return p[0] + (C + C + C)/(C + G*G*G + p[1])

    return model(C, G, p)


def split_21(C, G):
    """Split 21: the PySR's final equation, its code as written, with the constants fitted on this split's training bins."""
    p = np.array([0.42500634278501626, 2.41341497305176, 38.73357451299238, 5.010465249343228])

    # PySR retracked30_speed_x20 on split 21 (rows in /home/dver/Documents/chemoeqmaster/chemoeqprimitive/data_retracked30, bins weighted equal): best hall-of-fame program by val score
    # score 0.010114 (val gain 0.029714 minus penalty), train gain 0.026869 bits/bin
    # 4 parameters, 58 syntax-tree nodes (chemoeq count)
    # equation (constants fitted on train): speed = 5.010465249343228/(0.42500634278501626 + (-C/log(C + 2.41341497305176) + 2*G)/(C + 38.73357451299238))


    def model(C, G, p):
        return p[3]/(p[0] + (-C/np.log(C + p[1]) + 2*G)/(C + p[2]))

    return model(C, G, p)


def split_22(C, G):
    """Split 22: the PySR's final equation, its code as written, with the constants fitted on this split's training bins."""
    p = np.array([15.691294104812666, 2.584573067584726, 376.1489226621783, 9.788995613354256])

    # PySR retracked30_speed_x20 on split 22 (rows in /home/dver/Documents/chemoeqmaster/chemoeqprimitive/data_retracked30, bins weighted equal): best hall-of-fame program by val score
    # score 0.006223 (val gain 0.026423 minus penalty), train gain 0.023014 bits/bin
    # 4 parameters, 61 syntax-tree nodes (chemoeq count)
    # equation (constants fitted on train): speed = 15.691294104812666 - 2.584573067584726*tanh((G*G - 1*376.1489226621783)/(C - 1*9.788995613354256))


    def model(C, G, p):
        return p[0] - p[1]*np.tanh((G*G - p[2])/(C - p[3]))

    return model(C, G, p)


def split_23(C, G):
    """Split 23: the PySR's final equation, its code as written, with the constants fitted on this split's training bins."""
    p = np.array([0.011379162700405327, 15.28547666569322])

    # PySR retracked30_speed_x20 on split 23 (rows in /home/dver/Documents/chemoeqmaster/chemoeqprimitive/data_retracked30, bins weighted equal): best hall-of-fame program by val score
    # score -0.001995 (val gain 0.009405 minus penalty), train gain 0.010764 bits/bin
    # 2 parameters, 37 syntax-tree nodes (chemoeq count)
    # equation (constants fitted on train): speed = exp(-G + G/(G - 1*0.011379162700405327)) + 15.28547666569322


    def model(C, G, p):
        return p[1] + np.exp(-G + G/(G - p[0]))

    return model(C, G, p)


def split_24(C, G):
    """Split 24: the PySR's final equation, its code as written, with the constants fitted on this split's training bins."""
    p = np.array([-7.234041914901357, 16.024750040859367, 3418.6599346998723])

    # PySR retracked30_speed_x20 on split 24 (rows in /home/dver/Documents/chemoeqmaster/chemoeqprimitive/data_retracked30, bins weighted equal): best hall-of-fame program by val score
    # score 0.000161 (val gain 0.016561 minus penalty), train gain 0.015998 bits/bin
    # 3 parameters, 52 syntax-tree nodes (chemoeq count)
    # equation (constants fitted on train): speed = tanh((3418.6599346998723 - C)/(C - 7.234041914901357)) + 16.024750040859367


    def model(C, G, p):
        return p[1] + np.tanh((-C + p[2])/(C + p[0]))

    return model(C, G, p)


def split_25(C, G):
    """Split 25: the PySR's final equation, its code as written, with the constants fitted on this split's training bins."""
    p = np.array([-5.231486506988491, -6.2787035056616824, 12.030982602077763, 15.904373043687325])

    # PySR retracked30_speed_x20 on split 25 (rows in /home/dver/Documents/chemoeqmaster/chemoeqprimitive/data_retracked30, bins weighted equal): best hall-of-fame program by val score
    # score 0.001281 (val gain 0.021681 minus penalty), train gain 0.016470 bits/bin
    # 4 parameters, 62 syntax-tree nodes (chemoeq count)
    # equation (constants fitted on train): speed = exp(C/(-6.2787035056616824))*(-5.231486506988491) - tanh(G - 1*12.030982602077763) + 15.904373043687325


    def model(C, G, p):
        return p[0]*np.exp(C/p[1]) + p[3] - np.tanh(G - p[2])

    return model(C, G, p)


def split_26(C, G):
    """Split 26: the PySR's final equation, its code as written, with the constants fitted on this split's training bins."""
    p = np.array([-2.5244560319746103, -2.972789402605102, 0.2607214920622946, 2.2824405489034225])

    # PySR retracked30_speed_x20 on split 26 (rows in /home/dver/Documents/chemoeqmaster/chemoeqprimitive/data_retracked30, bins weighted equal): best hall-of-fame program by val score
    # score -0.000636 (val gain 0.016964 minus penalty), train gain 0.019115 bits/bin
    # 4 parameters, 48 syntax-tree nodes (chemoeq count)
    # equation (constants fitted on train): speed = (C/(C - C/(G - 1*(-2.5244560319746103)) + 2.2824405489034225) - 1*(-2.972789402605102))/0.2607214920622946


    def model(C, G, p):
        return (C/(C - C/(G - p[0]) + p[3]) - p[1])/p[2]

    return model(C, G, p)


def split_27(C, G):
    """Split 27: the PySR's final equation, its code as written, with the constants fitted on this split's training bins."""
    p = np.array([-0.0003985293037581759, 16.34520478998658])

    # PySR retracked30_speed_x20 on split 27 (rows in /home/dver/Documents/chemoeqmaster/chemoeqprimitive/data_retracked30, bins weighted equal): best hall-of-fame program by val score
    # score 0.000732 (val gain 0.015332 minus penalty), train gain 0.017669 bits/bin
    # 2 parameters, 53 syntax-tree nodes (chemoeq count)
    # equation (constants fitted on train): speed = tanh(C*C*(-0.0003985293037581759) + C - 1*16.34520478998658) + 16.34520478998658


    def model(C, G, p):
        return p[1] + np.tanh(C**2*p[0] + C - p[1])

    return model(C, G, p)


def split_28(C, G):
    """Split 28: the PySR's final equation, its code as written, with the constants fitted on this split's training bins."""
    p = np.array([-5.285065776389007, 19.206551352321096, 7.820186449571616])

    # PySR retracked30_speed_x20 on split 28 (rows in /home/dver/Documents/chemoeqmaster/chemoeqprimitive/data_retracked30, bins weighted equal): best hall-of-fame program by val score
    # score 0.002920 (val gain 0.020120 minus penalty), train gain 0.020575 bits/bin
    # 3 parameters, 56 syntax-tree nodes (chemoeq count)
    # equation (constants fitted on train): speed = -log(G + 7.820186449571616) + 19.206551352321096 - 5.2850657763890069*exp(-C/(G + 7.820186449571616))


    def model(C, G, p):
        return p[0]*np.exp(-C/(G + p[2])) + p[1] - np.log(G + p[2])

    return model(C, G, p)


def split_29(C, G):
    """Split 29: the PySR's final equation, its code as written, with the constants fitted on this split's training bins."""
    p = np.array([-2.4450486491396712, -4.685441200565517, 14.455205244292868])

    # PySR retracked30_speed_x20 on split 29 (rows in /home/dver/Documents/chemoeqmaster/chemoeqprimitive/data_retracked30, bins weighted equal): best hall-of-fame program by val score
    # score 0.002172 (val gain 0.018372 minus penalty), train gain 0.019295 bits/bin
    # 3 parameters, 51 syntax-tree nodes (chemoeq count)
    # equation (constants fitted on train): speed = 14.455205244292868 - 14.455205244292868/(-G - 4.685441200565517) + 14.455205244292868/(-C - 2.4450486491396712)


    def model(C, G, p):
        return p[2] - p[2]/(-G + p[1]) + p[2]/(-C + p[0])

    return model(C, G, p)


MODELS = {0: split_0, 1: split_1, 2: split_2, 3: split_3, 4: split_4, 5: split_5, 6: split_6, 7: split_7, 8: split_8, 9: split_9, 10: split_10, 11: split_11, 12: split_12, 13: split_13, 14: split_14, 15: split_15, 16: split_16, 17: split_17, 18: split_18, 19: split_19, 20: split_20, 21: split_21, 22: split_22, 23: split_23, 24: split_24, 25: split_25, 26: split_26, 27: split_27, 28: split_28, 29: split_29}
```
