## Supplemental file 1 for "Understanding chemotaxis through AI-guided equation discovery from quantitative experimental data": S29_pysr_speed_complexity_penalty_x30.py

```
"""S29 Table as Python: PySR equations for speed, complexity penalty ×30.

split_<r>(C, G) gives the predicted speed (µm/min) of split r (30 splits: 0-29); C is the concentration in nM, G the
gradient in nM/um, both NumPy arrays (or numbers). Each function holds the program exactly as it was written,
called with its fitted constants p.
"""
import math

import numpy as np


def split_0(C, G):
    """Split 0: the PySR's final equation, its code as written, with the constants fitted on this split's training bins."""
    p = np.array([16.317407103350217])

    # PySR retracked30_speed_x30 on split 0 (rows in /home/dver/Documents/chemoeqmaster/chemoeqprimitive/data_retracked30, bins weighted equal): best hall-of-fame program by val score
    # score -0.008153 (val gain 0.002647 minus penalty), train gain 0.002236 bits/bin
    # 1 parameters, 26 syntax-tree nodes (chemoeq count)
    # equation (constants fitted on train): speed = 16.317407103350217 - exp(-C + G)


    def model(C, G, p):
        return p[0] - np.exp(-C + G)

    return model(C, G, p)


def split_1(C, G):
    """Split 1: the PySR's final equation, its code as written, with the constants fitted on this split's training bins."""
    p = np.array([10.521176672005788, 14.621834891826264, 18.555917677128452])

    # PySR retracked30_speed_x30 on split 1 (rows in /home/dver/Documents/chemoeqmaster/chemoeqprimitive/data_retracked30, bins weighted equal): best hall-of-fame program by val score
    # score 0.003653 (val gain 0.029453 minus penalty), train gain 0.021772 bits/bin
    # 3 parameters, 56 syntax-tree nodes (chemoeq count)
    # equation (constants fitted on train): speed = 14.621834891826264*log(3*C + 10.521176672005788)/log(C + 6*G**2 + 18.555917677128452)


    def model(C, G, p):
        return p[1]*np.log(3*C + p[0])/np.log(C + 6*G**2 + p[2])

    return model(C, G, p)


def split_2(C, G):
    """Split 2: the PySR's final equation, its code as written, with the constants fitted on this split's training bins."""
    p = np.array([19.039343877814517, 9.880357482717777])

    # PySR retracked30_speed_x30 on split 2 (rows in /home/dver/Documents/chemoeqmaster/chemoeqprimitive/data_retracked30, bins weighted equal): best hall-of-fame program by val score
    # score -0.008080 (val gain 0.006020 minus penalty), train gain 0.009198 bits/bin
    # 2 parameters, 27 syntax-tree nodes (chemoeq count)
    # equation (constants fitted on train): speed = 19.039343877814517 - log(G + 9.880357482717777)


    def model(C, G, p):
        return p[0] - np.log(G + p[1])

    return model(C, G, p)


def split_3(C, G):
    """Split 3: the PySR's final equation, its code as written, with the constants fitted on this split's training bins."""
    p = np.array([1.6002439210947534, 16.431072420237772])

    # PySR retracked30_speed_x30 on split 3 (rows in /home/dver/Documents/chemoeqmaster/chemoeqprimitive/data_retracked30, bins weighted equal): best hall-of-fame program by val score
    # score -0.006029 (val gain 0.008671 minus penalty), train gain 0.007394 bits/bin
    # 2 parameters, 29 syntax-tree nodes (chemoeq count)
    # equation (constants fitted on train): speed = 16.431072420237772 - exp(1.6002439210947534 - C)


    def model(C, G, p):
        return p[1] - np.exp(-C + p[0])

    return model(C, G, p)


def split_4(C, G):
    """Split 4: the PySR's final equation, its code as written, with the constants fitted on this split's training bins."""
    p = np.array([1.5477335376817163, 16.4024891268864])

    # PySR retracked30_speed_x30 on split 4 (rows in /home/dver/Documents/chemoeqmaster/chemoeqprimitive/data_retracked30, bins weighted equal): best hall-of-fame program by val score
    # score -0.005354 (val gain 0.009346 minus penalty), train gain 0.007625 bits/bin
    # 2 parameters, 29 syntax-tree nodes (chemoeq count)
    # equation (constants fitted on train): speed = 16.4024891268864 - exp(1.5477335376817163 - C)


    def model(C, G, p):
        return p[1] - np.exp(-C + p[0])

    return model(C, G, p)


def split_5(C, G):
    """Split 5: the PySR's final equation, its code as written, with the constants fitted on this split's training bins."""
    p = np.array([-0.3529426109821589, -523.7157693950862, -7.2946617572993695, 15.19625997266255])

    # PySR retracked30_speed_x30 on split 5 (rows in /home/dver/Documents/chemoeqmaster/chemoeqprimitive/data_retracked30, bins weighted equal): best hall-of-fame program by val score
    # score -0.006765 (val gain 0.021135 minus penalty), train gain 0.022499 bits/bin
    # 4 parameters, 53 syntax-tree nodes (chemoeq count)
    # equation (constants fitted on train): speed = tanh(-523.7157693950862/(C - 7.294661757299369))/(-0.3529426109821589) + 15.19625997266255


    def model(C, G, p):
        return p[3] + np.tanh(p[1]/(C + p[2]))/p[0]

    return model(C, G, p)


def split_6(C, G):
    """Split 6: the PySR's final equation, its code as written, with the constants fitted on this split's training bins."""
    p = np.array([1.6636908686665879, 15.68351319802564])

    # PySR retracked30_speed_x30 on split 6 (rows in /home/dver/Documents/chemoeqmaster/chemoeqprimitive/data_retracked30, bins weighted equal): best hall-of-fame program by val score
    # score -0.006157 (val gain 0.014243 minus penalty), train gain 0.013993 bits/bin
    # 2 parameters, 48 syntax-tree nodes (chemoeq count)
    # equation (constants fitted on train): speed = -exp(1.663690868666588 - C) + exp(-G*G + G) + 15.68351319802564


    def model(C, G, p):
        return p[1] - np.exp(-C + p[0]) + np.exp(-G*G + G)

    return model(C, G, p)


def split_7(C, G):
    """Split 7: the PySR's final equation, its code as written, with the constants fitted on this split's training bins."""
    p = np.array([16.3550216836002])

    # PySR retracked30_speed_x30 on split 7 (rows in /home/dver/Documents/chemoeqmaster/chemoeqprimitive/data_retracked30, bins weighted equal): best hall-of-fame program by val score
    # score -0.008235 (val gain 0.000165 minus penalty), train gain 0.000022 bits/bin
    # 1 parameters, 18 syntax-tree nodes (chemoeq count)
    # equation (constants fitted on train): speed = 16.3550216836002


    def model(C, G, p):
        return p[0] + 0.0 * C

    return model(C, G, p)


def split_8(C, G):
    """Split 8: the PySR's final equation, its code as written, with the constants fitted on this split's training bins."""
    p = np.array([-14.671790453283181, -5.588392075959374])

    # PySR retracked30_speed_x30 on split 8 (rows in /home/dver/Documents/chemoeqmaster/chemoeqprimitive/data_retracked30, bins weighted equal): best hall-of-fame program by val score
    # score -0.004565 (val gain 0.014635 minus penalty), train gain 0.011828 bits/bin
    # 2 parameters, 44 syntax-tree nodes (chemoeq count)
    # equation (constants fitted on train): speed = (C + C)/(G*G*G - (-C - 5.588392075959374)) - 1*(-14.671790453283181)


    def model(C, G, p):
        return -p[0] + (C + C)/(C + G*G*G - p[1])

    return model(C, G, p)


def split_9(C, G):
    """Split 9: the PySR's final equation, its code as written, with the constants fitted on this split's training bins."""
    p = np.array([1.6309440845035232, 15.797939213226382])

    # PySR retracked30_speed_x30 on split 9 (rows in /home/dver/Documents/chemoeqmaster/chemoeqprimitive/data_retracked30, bins weighted equal): best hall-of-fame program by val score
    # score -0.004088 (val gain 0.016312 minus penalty), train gain 0.013563 bits/bin
    # 2 parameters, 48 syntax-tree nodes (chemoeq count)
    # equation (constants fitted on train): speed = -exp(1.6309440845035232 - C) + exp(-G*G + G) + 15.797939213226382


    def model(C, G, p):
        return p[1] - np.exp(-C + p[0]) + np.exp(-G*G + G)

    return model(C, G, p)


def split_10(C, G):
    """Split 10: the PySR's final equation, its code as written, with the constants fitted on this split's training bins."""
    p = np.array([10.820513593598974, 19.12205448142381])

    # PySR retracked30_speed_x30 on split 10 (rows in /home/dver/Documents/chemoeqmaster/chemoeqprimitive/data_retracked30, bins weighted equal): best hall-of-fame program by val score
    # score -0.008185 (val gain 0.005915 minus penalty), train gain 0.008502 bits/bin
    # 2 parameters, 27 syntax-tree nodes (chemoeq count)
    # equation (constants fitted on train): speed = 19.12205448142381 - log(G + 10.820513593598974)


    def model(C, G, p):
        return p[1] - np.log(G + p[0])

    return model(C, G, p)


def split_11(C, G):
    """Split 11: the PySR's final equation, its code as written, with the constants fitted on this split's training bins."""
    p = np.array([18.874684275618264, 6.290495984838442])

    # PySR retracked30_speed_x30 on split 11 (rows in /home/dver/Documents/chemoeqmaster/chemoeqprimitive/data_retracked30, bins weighted equal): best hall-of-fame program by val score
    # score -0.007482 (val gain 0.006618 minus penalty), train gain 0.009338 bits/bin
    # 2 parameters, 27 syntax-tree nodes (chemoeq count)
    # equation (constants fitted on train): speed = 18.874684275618264 - log(G + 6.290495984838442)


    def model(C, G, p):
        return p[0] - np.log(G + p[1])

    return model(C, G, p)


def split_12(C, G):
    """Split 12: the PySR's final equation, its code as written, with the constants fitted on this split's training bins."""
    p = np.array([-12.56750800225891, 37.20258065713174])

    # PySR retracked30_speed_x30 on split 12 (rows in /home/dver/Documents/chemoeqmaster/chemoeqprimitive/data_retracked30, bins weighted equal): best hall-of-fame program by val score
    # score -0.005247 (val gain 0.014853 minus penalty), train gain 0.016636 bits/bin
    # 2 parameters, 47 syntax-tree nodes (chemoeq count)
    # equation (constants fitted on train): speed = (C + C)*(C + C)/(C*(C + G*G) + 37.20258065713174) - 1*(-12.56750800225891)


    def model(C, G, p):
        return -p[0] + (C + C)**2/(C*(C + G*G) + p[1])

    return model(C, G, p)


def split_13(C, G):
    """Split 13: the PySR's final equation, its code as written, with the constants fitted on this split's training bins."""
    p = np.array([13.924971200848558, 19.29997485515925])

    # PySR retracked30_speed_x30 on split 13 (rows in /home/dver/Documents/chemoeqmaster/chemoeqprimitive/data_retracked30, bins weighted equal): best hall-of-fame program by val score
    # score -0.004798 (val gain 0.009302 minus penalty), train gain 0.007773 bits/bin
    # 2 parameters, 27 syntax-tree nodes (chemoeq count)
    # equation (constants fitted on train): speed = 19.29997485515925 - log(G + 13.924971200848558)


    def model(C, G, p):
        return p[1] - np.log(G + p[0])

    return model(C, G, p)


def split_14(C, G):
    """Split 14: the PySR's final equation, its code as written, with the constants fitted on this split's training bins."""
    p = np.array([18.982265353042667, 9.303518974558276])

    # PySR retracked30_speed_x30 on split 14 (rows in /home/dver/Documents/chemoeqmaster/chemoeqprimitive/data_retracked30, bins weighted equal): best hall-of-fame program by val score
    # score -0.006311 (val gain 0.007789 minus penalty), train gain 0.008006 bits/bin
    # 2 parameters, 27 syntax-tree nodes (chemoeq count)
    # equation (constants fitted on train): speed = 18.982265353042667 - log(G + 9.303518974558276)


    def model(C, G, p):
        return p[0] - np.log(G + p[1])

    return model(C, G, p)


def split_15(C, G):
    """Split 15: the PySR's final equation, its code as written, with the constants fitted on this split's training bins."""
    p = np.array([-2.146431066141073, 0.18855671998517234])

    # PySR retracked30_speed_x30 on split 15 (rows in /home/dver/Documents/chemoeqmaster/chemoeqprimitive/data_retracked30, bins weighted equal): best hall-of-fame program by val score
    # score -0.003010 (val gain 0.015290 minus penalty), train gain 0.015041 bits/bin
    # 2 parameters, 41 syntax-tree nodes (chemoeq count)
    # equation (constants fitted on train): speed = (C/(C + G*G - 1*(-2.146431066141073)) - 1*(-2.146431066141073))/0.18855671998517234


    def model(C, G, p):
        return (C/(C + G*G - p[0]) - p[0])/p[1]

    return model(C, G, p)


def split_16(C, G):
    """Split 16: the PySR's final equation, its code as written, with the constants fitted on this split's training bins."""
    p = np.array([1.55288051017195, 16.462337296286734])

    # PySR retracked30_speed_x30 on split 16 (rows in /home/dver/Documents/chemoeqmaster/chemoeqprimitive/data_retracked30, bins weighted equal): best hall-of-fame program by val score
    # score -0.004440 (val gain 0.010260 minus penalty), train gain 0.005998 bits/bin
    # 2 parameters, 29 syntax-tree nodes (chemoeq count)
    # equation (constants fitted on train): speed = 16.462337296286734 - exp(1.55288051017195 - C)


    def model(C, G, p):
        return p[1] - np.exp(-C + p[0])

    return model(C, G, p)


def split_17(C, G):
    """Split 17: the PySR's final equation, its code as written, with the constants fitted on this split's training bins."""
    p = np.array([16.34575103194177])

    # PySR retracked30_speed_x30 on split 17 (rows in /home/dver/Documents/chemoeqmaster/chemoeqprimitive/data_retracked30, bins weighted equal): best hall-of-fame program by val score
    # score -0.008308 (val gain 0.000092 minus penalty), train gain 0.000032 bits/bin
    # 1 parameters, 18 syntax-tree nodes (chemoeq count)
    # equation (constants fitted on train): speed = 16.34575103194177


    def model(C, G, p):
        return p[0] + 0.0 * C

    return model(C, G, p)


def split_18(C, G):
    """Split 18: the PySR's final equation, its code as written, with the constants fitted on this split's training bins."""
    p = np.array([-5.23730525338477, 19.053936430205482, 8.533822042755531])

    # PySR retracked30_speed_x30 on split 18 (rows in /home/dver/Documents/chemoeqmaster/chemoeqprimitive/data_retracked30, bins weighted equal): best hall-of-fame program by val score
    # score -0.001033 (val gain 0.021467 minus penalty), train gain 0.014416 bits/bin
    # 3 parameters, 45 syntax-tree nodes (chemoeq count)
    # equation (constants fitted on train): speed = -log(G + 8.533822042755531) + 19.053936430205482 - 5.2373052533847697*exp(-C)


    def model(C, G, p):
        return p[0]*np.exp(-C) + p[1] - np.log(G + p[2])

    return model(C, G, p)


def split_19(C, G):
    """Split 19: the PySR's final equation, its code as written, with the constants fitted on this split's training bins."""
    p = np.array([16.441357064609477])

    # PySR retracked30_speed_x30 on split 19 (rows in /home/dver/Documents/chemoeqmaster/chemoeqprimitive/data_retracked30, bins weighted equal): best hall-of-fame program by val score
    # score -0.008305 (val gain 0.002495 minus penalty), train gain 0.001841 bits/bin
    # 1 parameters, 26 syntax-tree nodes (chemoeq count)
    # equation (constants fitted on train): speed = 16.441357064609477 - exp(-C + G)


    def model(C, G, p):
        return p[0] - np.exp(-C + G)

    return model(C, G, p)


def split_20(C, G):
    """Split 20: the PySR's final equation, its code as written, with the constants fitted on this split's training bins."""
    p = np.array([-0.020428286025727452, 15.623283908640069])

    # PySR retracked30_speed_x30 on split 20 (rows in /home/dver/Documents/chemoeqmaster/chemoeqprimitive/data_retracked30, bins weighted equal): best hall-of-fame program by val score
    # score -0.002052 (val gain 0.015348 minus penalty), train gain 0.009725 bits/bin
    # 2 parameters, 38 syntax-tree nodes (chemoeq count)
    # equation (constants fitted on train): speed = (G + G)/(G*G + G - 0.020428286025727452) + 15.623283908640069


    def model(C, G, p):
        return p[1] + (G + G)/(G + G*G + p[0])

    return model(C, G, p)


def split_21(C, G):
    """Split 21: the PySR's final equation, its code as written, with the constants fitted on this split's training bins."""
    p = np.array([-18.90224273356268, 18.90224273356268, 3.4897937604624634, 5.065719718045357])

    # PySR retracked30_speed_x30 on split 21 (rows in /home/dver/Documents/chemoeqmaster/chemoeqprimitive/data_retracked30, bins weighted equal): best hall-of-fame program by val score
    # score -0.004926 (val gain 0.020574 minus penalty), train gain 0.020593 bits/bin
    # 4 parameters, 45 syntax-tree nodes (chemoeq count)
    # equation (constants fitted on train): speed = -log(G + 5.065719718045357) + 18.90224273356268 - 18.90224273356268/(C + 3.4897937604624634)


    def model(C, G, p):
        return p[0]/(C + p[2]) + p[1] - np.log(G + p[3])

    return model(C, G, p)


def split_22(C, G):
    """Split 22: the PySR's final equation, its code as written, with the constants fitted on this split's training bins."""
    p = np.array([1.5330934468245991, 16.460994714013932])

    # PySR retracked30_speed_x30 on split 22 (rows in /home/dver/Documents/chemoeqmaster/chemoeqprimitive/data_retracked30, bins weighted equal): best hall-of-fame program by val score
    # score -0.003704 (val gain 0.010996 minus penalty), train gain 0.007117 bits/bin
    # 2 parameters, 29 syntax-tree nodes (chemoeq count)
    # equation (constants fitted on train): speed = 16.460994714013932 - exp(1.5330934468245991 - C)


    def model(C, G, p):
        return p[1] - np.exp(-C + p[0])

    return model(C, G, p)


def split_23(C, G):
    """Split 23: the PySR's final equation, its code as written, with the constants fitted on this split's training bins."""
    p = np.array([15.62938818171727])

    # PySR retracked30_speed_x30 on split 23 (rows in /home/dver/Documents/chemoeqmaster/chemoeqprimitive/data_retracked30, bins weighted equal): best hall-of-fame program by val score
    # score -0.007534 (val gain 0.004466 minus penalty), train gain 0.005000 bits/bin
    # 1 parameters, 30 syntax-tree nodes (chemoeq count)
    # equation (constants fitted on train): speed = exp(-G*G + G) + 15.62938818171727


    def model(C, G, p):
        return p[0] + np.exp(-G*G + G)

    return model(C, G, p)


def split_24(C, G):
    """Split 24: the PySR's final equation, its code as written, with the constants fitted on this split's training bins."""
    p = np.array([10.57739145949361, 13.63764612814545, 1787.208370646443, 265.438648710303, 4.558770669734609])

    # PySR retracked30_speed_x30 on split 24 (rows in /home/dver/Documents/chemoeqmaster/chemoeqprimitive/data_retracked30, bins weighted equal): best hall-of-fame program by val score
    # score -0.004733 (val gain 0.025567 minus penalty), train gain 0.022775 bits/bin
    # 5 parameters, 51 syntax-tree nodes (chemoeq count)
    # equation (constants fitted on train): speed = C/(((C + 13.63764612814545)/10.57739145949361)) + 4.558770669734609 + 1787.208370646443/(C + 265.438648710303)


    def model(C, G, p):
        return C*p[0]/(C + p[1]) + p[2]/(C + p[3]) + p[4]

    return model(C, G, p)


def split_25(C, G):
    """Split 25: the PySR's final equation, its code as written, with the constants fitted on this split's training bins."""
    p = np.array([-2545.325265322059, 15.377669886181902])

    # PySR retracked30_speed_x30 on split 25 (rows in /home/dver/Documents/chemoeqmaster/chemoeqprimitive/data_retracked30, bins weighted equal): best hall-of-fame program by val score
    # score 0.000889 (val gain 0.019789 minus penalty), train gain 0.017757 bits/bin
    # 2 parameters, 43 syntax-tree nodes (chemoeq count)
    # equation (constants fitted on train): speed = C/(15.377669886181902 - C*(C/(-2545.325265322059) - G)) + 15.377669886181902


    def model(C, G, p):
        return C/(-C*(C/p[0] - G) + p[1]) + p[1]

    return model(C, G, p)


def split_26(C, G):
    """Split 26: the PySR's final equation, its code as written, with the constants fitted on this split's training bins."""
    p = np.array([1.5457518596835238, 16.472554366382788])

    # PySR retracked30_speed_x30 on split 26 (rows in /home/dver/Documents/chemoeqmaster/chemoeqprimitive/data_retracked30, bins weighted equal): best hall-of-fame program by val score
    # score -0.005674 (val gain 0.009026 minus penalty), train gain 0.007829 bits/bin
    # 2 parameters, 29 syntax-tree nodes (chemoeq count)
    # equation (constants fitted on train): speed = 16.472554366382788 - exp(1.5457518596835238 - C)


    def model(C, G, p):
        return p[1] - np.exp(-C + p[0])

    return model(C, G, p)


def split_27(C, G):
    """Split 27: the PySR's final equation, its code as written, with the constants fitted on this split's training bins."""
    p = np.array([1.5182028234562157, 16.455075092072775])

    # PySR retracked30_speed_x30 on split 27 (rows in /home/dver/Documents/chemoeqmaster/chemoeqprimitive/data_retracked30, bins weighted equal): best hall-of-fame program by val score
    # score -0.004842 (val gain 0.009858 minus penalty), train gain 0.007124 bits/bin
    # 2 parameters, 29 syntax-tree nodes (chemoeq count)
    # equation (constants fitted on train): speed = 16.455075092072775 - exp(1.5182028234562157 - C)


    def model(C, G, p):
        return p[1] - np.exp(-C + p[0])

    return model(C, G, p)


def split_28(C, G):
    """Split 28: the PySR's final equation, its code as written, with the constants fitted on this split's training bins."""
    p = np.array([-18.558226964052277, 19.050511151284287, 3.3486047265962013, 5.2477919680894605])

    # PySR retracked30_speed_x30 on split 28 (rows in /home/dver/Documents/chemoeqmaster/chemoeqprimitive/data_retracked30, bins weighted equal): best hall-of-fame program by val score
    # score -0.006869 (val gain 0.018631 minus penalty), train gain 0.019693 bits/bin
    # 4 parameters, 45 syntax-tree nodes (chemoeq count)
    # equation (constants fitted on train): speed = -log(G + 5.2477919680894605) + 19.050511151284287 - 18.558226964052277/(C + 3.3486047265962013)


    def model(C, G, p):
        return p[0]/(C + p[2]) + p[1] - np.log(G + p[3])

    return model(C, G, p)


def split_29(C, G):
    """Split 29: the PySR's final equation, its code as written, with the constants fitted on this split's training bins."""
    p = np.array([19.077353773237025, 9.937279308729257])

    # PySR retracked30_speed_x30 on split 29 (rows in /home/dver/Documents/chemoeqmaster/chemoeqprimitive/data_retracked30, bins weighted equal): best hall-of-fame program by val score
    # score -0.006272 (val gain 0.007828 minus penalty), train gain 0.009259 bits/bin
    # 2 parameters, 27 syntax-tree nodes (chemoeq count)
    # equation (constants fitted on train): speed = 19.077353773237025 - log(G + 9.937279308729257)


    def model(C, G, p):
        return p[0] - np.log(G + p[1])

    return model(C, G, p)


MODELS = {0: split_0, 1: split_1, 2: split_2, 3: split_3, 4: split_4, 5: split_5, 6: split_6, 7: split_7, 8: split_8, 9: split_9, 10: split_10, 11: split_11, 12: split_12, 13: split_13, 14: split_14, 15: split_15, 16: split_16, 17: split_17, 18: split_18, 19: split_19, 20: split_20, 21: split_21, 22: split_22, 23: split_23, 24: split_24, 25: split_25, 26: split_26, 27: split_27, 28: split_28, 29: split_29}
```
