## Supplemental file 1 for "Understanding chemotaxis through AI-guided equation discovery from quantitative experimental data": S30_pysr_speed_complexity_penalty_x100.py

```
"""S30 Table as Python: PySR equations for speed, complexity penalty ×100.

split_<r>(C, G) gives the predicted speed (µm/min) of split r (30 splits: 0-29); C is the concentration in nM, G the
gradient in nM/um, both NumPy arrays (or numbers). Each function holds the program exactly as it was written,
called with its fitted constants p.
"""
import math

import numpy as np


def split_0(C, G):
    """Split 0: the PySR's final equation, its code as written, with the constants fitted on this split's training bins."""
    p = np.array([16.30300945770164])

    # PySR retracked30_speed_x100 on split 0 (rows in /home/dver/Documents/chemoeqmaster/chemoeqprimitive/data_retracked30, bins weighted equal): best hall-of-fame program by val score
    # score -0.028117 (val gain -0.000117 minus penalty), train gain 0.000101 bits/bin
    # 1 parameters, 18 syntax-tree nodes (chemoeq count)
    # equation (constants fitted on train): speed = 16.30300945770164


    def model(C, G, p):
        return p[0] + 0.0 * C

    return model(C, G, p)


def split_1(C, G):
    """Split 1: the PySR's final equation, its code as written, with the constants fitted on this split's training bins."""
    p = np.array([16.324557491633417])

    # PySR retracked30_speed_x100 on split 1 (rows in /home/dver/Documents/chemoeqmaster/chemoeqprimitive/data_retracked30, bins weighted equal): best hall-of-fame program by val score
    # score -0.027894 (val gain 0.000106 minus penalty), train gain 0.000061 bits/bin
    # 1 parameters, 18 syntax-tree nodes (chemoeq count)
    # equation (constants fitted on train): speed = 16.324557491633417


    def model(C, G, p):
        return p[0] + 0.0 * C

    return model(C, G, p)


def split_2(C, G):
    """Split 2: the PySR's final equation, its code as written, with the constants fitted on this split's training bins."""
    p = np.array([16.249165038974986])

    # PySR retracked30_speed_x100 on split 2 (rows in /home/dver/Documents/chemoeqmaster/chemoeqprimitive/data_retracked30, bins weighted equal): best hall-of-fame program by val score
    # score -0.027923 (val gain 0.000077 minus penalty), train gain 0.000246 bits/bin
    # 1 parameters, 18 syntax-tree nodes (chemoeq count)
    # equation (constants fitted on train): speed = 16.249165038974986


    def model(C, G, p):
        return p[0] + 0.0 * C

    return model(C, G, p)


def split_3(C, G):
    """Split 3: the PySR's final equation, its code as written, with the constants fitted on this split's training bins."""
    p = np.array([16.310981075220056])

    # PySR retracked30_speed_x100 on split 3 (rows in /home/dver/Documents/chemoeqmaster/chemoeqprimitive/data_retracked30, bins weighted equal): best hall-of-fame program by val score
    # score -0.028006 (val gain -0.000006 minus penalty), train gain 0.000085 bits/bin
    # 1 parameters, 18 syntax-tree nodes (chemoeq count)
    # equation (constants fitted on train): speed = -C + C + 16.310981075220056


    def model(C, G, p):
        return p[0] + 0.0 * C

    return model(C, G, p)


def split_4(C, G):
    """Split 4: the PySR's final equation, its code as written, with the constants fitted on this split's training bins."""
    p = np.array([16.276696514396285])

    # PySR retracked30_speed_x100 on split 4 (rows in /home/dver/Documents/chemoeqmaster/chemoeqprimitive/data_retracked30, bins weighted equal): best hall-of-fame program by val score
    # score -0.027796 (val gain 0.000204 minus penalty), train gain 0.000164 bits/bin
    # 1 parameters, 18 syntax-tree nodes (chemoeq count)
    # equation (constants fitted on train): speed = 16.276696514396285


    def model(C, G, p):
        return p[0] + 0.0 * C

    return model(C, G, p)


def split_5(C, G):
    """Split 5: the PySR's final equation, its code as written, with the constants fitted on this split's training bins."""
    p = np.array([16.272753326312486])

    # PySR retracked30_speed_x100 on split 5 (rows in /home/dver/Documents/chemoeqmaster/chemoeqprimitive/data_retracked30, bins weighted equal): best hall-of-fame program by val score
    # score -0.027911 (val gain 0.000089 minus penalty), train gain 0.000175 bits/bin
    # 1 parameters, 18 syntax-tree nodes (chemoeq count)
    # equation (constants fitted on train): speed = 16.272753326312486


    def model(C, G, p):
        return p[0] + 0.0 * C

    return model(C, G, p)


def split_6(C, G):
    """Split 6: the PySR's final equation, its code as written, with the constants fitted on this split's training bins."""
    p = np.array([16.204906330264954])

    # PySR retracked30_speed_x100 on split 6 (rows in /home/dver/Documents/chemoeqmaster/chemoeqprimitive/data_retracked30, bins weighted equal): best hall-of-fame program by val score
    # score -0.028446 (val gain -0.000446 minus penalty), train gain 0.000412 bits/bin
    # 1 parameters, 18 syntax-tree nodes (chemoeq count)
    # equation (constants fitted on train): speed = -C + C + 16.204906330264954


    def model(C, G, p):
        return p[0] + 0.0 * C

    return model(C, G, p)


def split_7(C, G):
    """Split 7: the PySR's final equation, its code as written, with the constants fitted on this split's training bins."""
    p = np.array([16.355021682785235])

    # PySR retracked30_speed_x100 on split 7 (rows in /home/dver/Documents/chemoeqmaster/chemoeqprimitive/data_retracked30, bins weighted equal): best hall-of-fame program by val score
    # score -0.027835 (val gain 0.000165 minus penalty), train gain 0.000022 bits/bin
    # 1 parameters, 18 syntax-tree nodes (chemoeq count)
    # equation (constants fitted on train): speed = 16.355021682785235


    def model(C, G, p):
        return p[0] + 0.0 * C

    return model(C, G, p)


def split_8(C, G):
    """Split 8: the PySR's final equation, its code as written, with the constants fitted on this split's training bins."""
    p = np.array([16.296536009816748])

    # PySR retracked30_speed_x100 on split 8 (rows in /home/dver/Documents/chemoeqmaster/chemoeqprimitive/data_retracked30, bins weighted equal): best hall-of-fame program by val score
    # score -0.027717 (val gain 0.000283 minus penalty), train gain 0.000115 bits/bin
    # 1 parameters, 18 syntax-tree nodes (chemoeq count)
    # equation (constants fitted on train): speed = -C + C + 16.296536009816748


    def model(C, G, p):
        return p[0] + 0.0 * C

    return model(C, G, p)


def split_9(C, G):
    """Split 9: the PySR's final equation, its code as written, with the constants fitted on this split's training bins."""
    p = np.array([16.33268846013778])

    # PySR retracked30_speed_x100 on split 9 (rows in /home/dver/Documents/chemoeqmaster/chemoeqprimitive/data_retracked30, bins weighted equal): best hall-of-fame program by val score
    # score -0.027942 (val gain 0.000058 minus penalty), train gain 0.000049 bits/bin
    # 1 parameters, 18 syntax-tree nodes (chemoeq count)
    # equation (constants fitted on train): speed = 16.33268846013778


    def model(C, G, p):
        return p[0] + 0.0 * C

    return model(C, G, p)


def split_10(C, G):
    """Split 10: the PySR's final equation, its code as written, with the constants fitted on this split's training bins."""
    p = np.array([16.274254320480303])

    # PySR retracked30_speed_x100 on split 10 (rows in /home/dver/Documents/chemoeqmaster/chemoeqprimitive/data_retracked30, bins weighted equal): best hall-of-fame program by val score
    # score -0.028053 (val gain -0.000053 minus penalty), train gain 0.000171 bits/bin
    # 1 parameters, 18 syntax-tree nodes (chemoeq count)
    # equation (constants fitted on train): speed = -C + C + 16.274254320480303


    def model(C, G, p):
        return p[0] + 0.0 * C

    return model(C, G, p)


def split_11(C, G):
    """Split 11: the PySR's final equation, its code as written, with the constants fitted on this split's training bins."""
    p = np.array([16.404720931290612])

    # PySR retracked30_speed_x100 on split 11 (rows in /home/dver/Documents/chemoeqmaster/chemoeqprimitive/data_retracked30, bins weighted equal): best hall-of-fame program by val score
    # score -0.028019 (val gain -0.000019 minus penalty), train gain 0.000000 bits/bin
    # 1 parameters, 18 syntax-tree nodes (chemoeq count)
    # equation (constants fitted on train): speed = 16.404720931290612


    def model(C, G, p):
        return p[0] + 0.0 * C

    return model(C, G, p)


def split_12(C, G):
    """Split 12: the PySR's final equation, its code as written, with the constants fitted on this split's training bins."""
    p = np.array([16.239828226559755])

    # PySR retracked30_speed_x100 on split 12 (rows in /home/dver/Documents/chemoeqmaster/chemoeqprimitive/data_retracked30, bins weighted equal): best hall-of-fame program by val score
    # score -0.027972 (val gain 0.000028 minus penalty), train gain 0.000277 bits/bin
    # 1 parameters, 18 syntax-tree nodes (chemoeq count)
    # equation (constants fitted on train): speed = -C + C + 16.239828226559755


    def model(C, G, p):
        return p[0] + 0.0 * C

    return model(C, G, p)


def split_13(C, G):
    """Split 13: the PySR's final equation, its code as written, with the constants fitted on this split's training bins."""
    p = np.array([16.251773177648165])

    # PySR retracked30_speed_x100 on split 13 (rows in /home/dver/Documents/chemoeqmaster/chemoeqprimitive/data_retracked30, bins weighted equal): best hall-of-fame program by val score
    # score -0.028183 (val gain -0.000183 minus penalty), train gain 0.000237 bits/bin
    # 1 parameters, 18 syntax-tree nodes (chemoeq count)
    # equation (constants fitted on train): speed = 16.251773177648165


    def model(C, G, p):
        return p[0] + 0.0 * C

    return model(C, G, p)


def split_14(C, G):
    """Split 14: the PySR's final equation, its code as written, with the constants fitted on this split's training bins."""
    p = np.array([16.257471226910596])

    # PySR retracked30_speed_x100 on split 14 (rows in /home/dver/Documents/chemoeqmaster/chemoeqprimitive/data_retracked30, bins weighted equal): best hall-of-fame program by val score
    # score -0.027791 (val gain 0.000209 minus penalty), train gain 0.000219 bits/bin
    # 1 parameters, 18 syntax-tree nodes (chemoeq count)
    # equation (constants fitted on train): speed = 16.257471226910596


    def model(C, G, p):
        return p[0] + 0.0 * C

    return model(C, G, p)


def split_15(C, G):
    """Split 15: the PySR's final equation, its code as written, with the constants fitted on this split's training bins."""
    p = np.array([16.241303775139706])

    # PySR retracked30_speed_x100 on split 15 (rows in /home/dver/Documents/chemoeqmaster/chemoeqprimitive/data_retracked30, bins weighted equal): best hall-of-fame program by val score
    # score -0.028063 (val gain -0.000063 minus penalty), train gain 0.000272 bits/bin
    # 1 parameters, 18 syntax-tree nodes (chemoeq count)
    # equation (constants fitted on train): speed = 16.241303775139706


    def model(C, G, p):
        return p[0] + 0.0 * C

    return model(C, G, p)


def split_16(C, G):
    """Split 16: the PySR's final equation, its code as written, with the constants fitted on this split's training bins."""
    p = np.array([16.362277492850456])

    # PySR retracked30_speed_x100 on split 16 (rows in /home/dver/Documents/chemoeqmaster/chemoeqprimitive/data_retracked30, bins weighted equal): best hall-of-fame program by val score
    # score -0.027913 (val gain 0.000087 minus penalty), train gain 0.000015 bits/bin
    # 1 parameters, 18 syntax-tree nodes (chemoeq count)
    # equation (constants fitted on train): speed = 16.362277492850456


    def model(C, G, p):
        return p[0] + 0.0 * C

    return model(C, G, p)


def split_17(C, G):
    """Split 17: the PySR's final equation, its code as written, with the constants fitted on this split's training bins."""
    p = np.array([16.34575103007947])

    # PySR retracked30_speed_x100 on split 17 (rows in /home/dver/Documents/chemoeqmaster/chemoeqprimitive/data_retracked30, bins weighted equal): best hall-of-fame program by val score
    # score -0.027908 (val gain 0.000092 minus penalty), train gain 0.000032 bits/bin
    # 1 parameters, 18 syntax-tree nodes (chemoeq count)
    # equation (constants fitted on train): speed = -C + C + 16.34575103007947


    def model(C, G, p):
        return p[0] + 0.0 * C

    return model(C, G, p)


def split_18(C, G):
    """Split 18: the PySR's final equation, its code as written, with the constants fitted on this split's training bins."""
    p = np.array([16.298946386491252])

    # PySR retracked30_speed_x100 on split 18 (rows in /home/dver/Documents/chemoeqmaster/chemoeqprimitive/data_retracked30, bins weighted equal): best hall-of-fame program by val score
    # score -0.027930 (val gain 0.000070 minus penalty), train gain 0.000110 bits/bin
    # 1 parameters, 18 syntax-tree nodes (chemoeq count)
    # equation (constants fitted on train): speed = -C + C + 16.298946386491252


    def model(C, G, p):
        return p[0] + 0.0 * C

    return model(C, G, p)


def split_19(C, G):
    """Split 19: the PySR's final equation, its code as written, with the constants fitted on this split's training bins."""
    p = np.array([16.430745654680365])

    # PySR retracked30_speed_x100 on split 19 (rows in /home/dver/Documents/chemoeqmaster/chemoeqprimitive/data_retracked30, bins weighted equal): best hall-of-fame program by val score
    # score -0.028184 (val gain -0.000184 minus penalty), train gain 0.000010 bits/bin
    # 1 parameters, 18 syntax-tree nodes (chemoeq count)
    # equation (constants fitted on train): speed = -C + C + 16.430745654680365


    def model(C, G, p):
        return p[0] + 0.0 * C

    return model(C, G, p)


def split_20(C, G):
    """Split 20: the PySR's final equation, its code as written, with the constants fitted on this split's training bins."""
    p = np.array([16.304267435789427])

    # PySR retracked30_speed_x100 on split 20 (rows in /home/dver/Documents/chemoeqmaster/chemoeqprimitive/data_retracked30, bins weighted equal): best hall-of-fame program by val score
    # score -0.028038 (val gain -0.000038 minus penalty), train gain 0.000099 bits/bin
    # 1 parameters, 18 syntax-tree nodes (chemoeq count)
    # equation (constants fitted on train): speed = 16.304267435789427


    def model(C, G, p):
        return p[0] + 0.0 * C

    return model(C, G, p)


def split_21(C, G):
    """Split 21: the PySR's final equation, its code as written, with the constants fitted on this split's training bins."""
    p = np.array([16.264493914804884])

    # PySR retracked30_speed_x100 on split 21 (rows in /home/dver/Documents/chemoeqmaster/chemoeqprimitive/data_retracked30, bins weighted equal): best hall-of-fame program by val score
    # score -0.028047 (val gain -0.000047 minus penalty), train gain 0.000198 bits/bin
    # 1 parameters, 18 syntax-tree nodes (chemoeq count)
    # equation (constants fitted on train): speed = 16.264493914804884


    def model(C, G, p):
        return p[0] + 0.0 * C

    return model(C, G, p)


def split_22(C, G):
    """Split 22: the PySR's final equation, its code as written, with the constants fitted on this split's training bins."""
    p = np.array([16.342373399684096])

    # PySR retracked30_speed_x100 on split 22 (rows in /home/dver/Documents/chemoeqmaster/chemoeqprimitive/data_retracked30, bins weighted equal): best hall-of-fame program by val score
    # score -0.027825 (val gain 0.000175 minus penalty), train gain 0.000036 bits/bin
    # 1 parameters, 18 syntax-tree nodes (chemoeq count)
    # equation (constants fitted on train): speed = 16.342373399684096


    def model(C, G, p):
        return p[0] + 0.0 * C

    return model(C, G, p)


def split_23(C, G):
    """Split 23: the PySR's final equation, its code as written, with the constants fitted on this split's training bins."""
    p = np.array([16.275664753347694])

    # PySR retracked30_speed_x100 on split 23 (rows in /home/dver/Documents/chemoeqmaster/chemoeqprimitive/data_retracked30, bins weighted equal): best hall-of-fame program by val score
    # score -0.028207 (val gain -0.000207 minus penalty), train gain 0.000167 bits/bin
    # 1 parameters, 18 syntax-tree nodes (chemoeq count)
    # equation (constants fitted on train): speed = 16.275664753347694


    def model(C, G, p):
        return p[0] + 0.0 * C

    return model(C, G, p)


def split_24(C, G):
    """Split 24: the PySR's final equation, its code as written, with the constants fitted on this split's training bins."""
    p = np.array([16.274059644798964])

    # PySR retracked30_speed_x100 on split 24 (rows in /home/dver/Documents/chemoeqmaster/chemoeqprimitive/data_retracked30, bins weighted equal): best hall-of-fame program by val score
    # score -0.028059 (val gain -0.000059 minus penalty), train gain 0.000171 bits/bin
    # 1 parameters, 18 syntax-tree nodes (chemoeq count)
    # equation (constants fitted on train): speed = 16.274059644798964


    def model(C, G, p):
        return p[0] + 0.0 * C

    return model(C, G, p)


def split_25(C, G):
    """Split 25: the PySR's final equation, its code as written, with the constants fitted on this split's training bins."""
    p = np.array([16.385503241302633])

    # PySR retracked30_speed_x100 on split 25 (rows in /home/dver/Documents/chemoeqmaster/chemoeqprimitive/data_retracked30, bins weighted equal): best hall-of-fame program by val score
    # score -0.027971 (val gain 0.000029 minus penalty), train gain 0.000002 bits/bin
    # 1 parameters, 18 syntax-tree nodes (chemoeq count)
    # equation (constants fitted on train): speed = 16.385503241302633


    def model(C, G, p):
        return p[0] + 0.0 * C

    return model(C, G, p)


def split_26(C, G):
    """Split 26: the PySR's final equation, its code as written, with the constants fitted on this split's training bins."""
    p = np.array([16.334070068854498])

    # PySR retracked30_speed_x100 on split 26 (rows in /home/dver/Documents/chemoeqmaster/chemoeqprimitive/data_retracked30, bins weighted equal): best hall-of-fame program by val score
    # score -0.028019 (val gain -0.000019 minus penalty), train gain 0.000047 bits/bin
    # 1 parameters, 18 syntax-tree nodes (chemoeq count)
    # equation (constants fitted on train): speed = 16.334070068854498


    def model(C, G, p):
        return p[0] + 0.0 * C

    return model(C, G, p)


def split_27(C, G):
    """Split 27: the PySR's final equation, its code as written, with the constants fitted on this split's training bins."""
    p = np.array([16.326302447070603])

    # PySR retracked30_speed_x100 on split 27 (rows in /home/dver/Documents/chemoeqmaster/chemoeqprimitive/data_retracked30, bins weighted equal): best hall-of-fame program by val score
    # score -0.027738 (val gain 0.000262 minus penalty), train gain 0.000058 bits/bin
    # 1 parameters, 18 syntax-tree nodes (chemoeq count)
    # equation (constants fitted on train): speed = 16.326302447070603


    def model(C, G, p):
        return p[0] + 0.0 * C

    return model(C, G, p)


def split_28(C, G):
    """Split 28: the PySR's final equation, its code as written, with the constants fitted on this split's training bins."""
    p = np.array([16.442080325693027])

    # PySR retracked30_speed_x100 on split 28 (rows in /home/dver/Documents/chemoeqmaster/chemoeqprimitive/data_retracked30, bins weighted equal): best hall-of-fame program by val score
    # score -0.028248 (val gain -0.000248 minus penalty), train gain 0.000019 bits/bin
    # 1 parameters, 18 syntax-tree nodes (chemoeq count)
    # equation (constants fitted on train): speed = 16.442080325693027


    def model(C, G, p):
        return p[0] + 0.0 * C

    return model(C, G, p)


def split_29(C, G):
    """Split 29: the PySR's final equation, its code as written, with the constants fitted on this split's training bins."""
    p = np.array([16.303947316136256])

    # PySR retracked30_speed_x100 on split 29 (rows in /home/dver/Documents/chemoeqmaster/chemoeqprimitive/data_retracked30, bins weighted equal): best hall-of-fame program by val score
    # score -0.027973 (val gain 0.000027 minus penalty), train gain 0.000099 bits/bin
    # 1 parameters, 18 syntax-tree nodes (chemoeq count)
    # equation (constants fitted on train): speed = 16.303947316136256


    def model(C, G, p):
        return p[0] + 0.0 * C

    return model(C, G, p)


MODELS = {0: split_0, 1: split_1, 2: split_2, 3: split_3, 4: split_4, 5: split_5, 6: split_6, 7: split_7, 8: split_8, 9: split_9, 10: split_10, 11: split_11, 12: split_12, 13: split_13, 14: split_14, 15: split_15, 16: split_16, 17: split_17, 18: split_18, 19: split_19, 20: split_20, 21: split_21, 22: split_22, 23: split_23, 24: split_24, 25: split_25, 26: split_26, 27: split_27, 28: split_28, 29: split_29}
```
