## Supplemental file 1 for "Understanding chemotaxis through AI-guided equation discovery from quantitative experimental data": S31_llm_cei_seed_equation_without_gc.py

````
"""S31 Table as Python: LLM equations for CEI, seed equation without G/C.

split_<r>(C, G) gives the predicted CEI of split r (30 splits: 0-29); C is the concentration in nM, G the
gradient in nM/um, both NumPy arrays (or numbers). Each function holds the program exactly as it was written,
called with its fitted constants p.
The search scored every prediction clipped to [-0.995, 0.995]; clip() below does the same.

Above each split_<r>() is the LLM's raw reply that proposed it, as a comment; RAW_REPLIES at the end
holds the same replies as strings (None for a seed program).
"""
import math

import numpy as np


# Split 0: the LLM's raw reply (iteration 23, prompt 4, 352 tokens, finish: stop); the equation below is its code block.
#   The data shows a sharp drop in chemotactic efficiency at high concentrations (e.g., C=1e5, G=100 drops to 0.114 from ~0.25 at lower C), suggesting receptor saturation or desensitization that suppresses the response more strongly than a simple bell curve; I will model this with a saturating activation for low C and a strong hyperbolic inhibition term $K_i^2/(C^2+K_i^2)$ for high C, combined with a relative gradient sensitivity $G/C$ that is also subject to saturation.
#
#   ```python
#   N_PARAMS = 4
#   PARAM_INIT = [0.6, 10.0, 1e4, 0.01]
#
#   def model(C, G, p):
#       A, K_act, K_inh, K_grad = p
#       c = np.maximum(C, 1e-9)
#       g = np.maximum(G, 0.0)
#
#       # Relative gradient with saturation to handle high G/C
#       rel_g = g / c
#       grad_sat = rel_g / (rel_g + K_grad)
#
#       # Concentration dependence: Activation at low C, Inhibition at high C
#       # Using Hill-like terms for smooth transitions
#       act = c**2 / (c**2 + K_act**2)
#       inh = K_inh**2 / (c**2 + K_inh**2)
#
#       cei = A * grad_sat * act * inh
#       return np.clip(cei, -0.995, 0.995)
#   ```
def split_0(C, G):
    """Split 0: the LLM's final equation, its code as written, with the constants fitted on this split's training bins."""
    p = np.array([0.6478199106123962, 6.309952558638165, 24989.84883613752, 0.00276845958938642])

    # best program by validation score: val gain 0.0924 bits/segment, fitted params [0.6478199106123962, 6.309952558638165, 24989.84883613752, 0.00276845958938642]
    # experiment no_history_retracked_seed2_cei_r0; likelihood MeanCEI(kappa_max=200.0)
    # score 0.090607 (val gain 0.092357 minus complexity penalty), train gain 0.081698 bits/segment
    # found in iteration 23, island 0; 4 parameters, 135 syntax-tree nodes
    # fitted parameters (maximum likelihood on the training conditions):
    #   p[0] = 0.6478199106
    #   p[1] = 6.309952559
    #   p[2] = 24989.84884
    #   p[3] = 0.002768459589
    # equation:
    #   cei = clip(p0 · rel_g/(rel_g + p3) · c^2/(c^2 + p1^2) · p2^2/(c^2 + p2^2), −0.995, 0.995)
    #     where c     = max(C, 1e-9)
    #           rel_g = max(G, 0)/c
    #     with  p0 = 0.6478, p1 = 6.31, p2 = 2.499e4, p3 = 0.002768
    # with the fitted values:
    #   cei = clip(0.6478 · rel_g/(rel_g + 0.002768) · c^2/(c^2 + 6.31^2) · 2.499e4^2/(c^2 + 2.499e4^2), −0.995, 0.995)
    #     where c     = max(C, 1e-9)
    #           rel_g = max(G, 0)/c
    # Written by the LLM: read it before running it outside chemoeq.


    def model(C, G, p):
        A, K_act, K_inh, K_grad = p
        c = np.maximum(C, 1e-9)
        g = np.maximum(G, 0.0)
    
        # Relative gradient with saturation to handle high G/C
        rel_g = g / c
        grad_sat = rel_g / (rel_g + K_grad)
    
        # Concentration dependence: Activation at low C, Inhibition at high C
        # Using Hill-like terms for smooth transitions
        act = c**2 / (c**2 + K_act**2)
        inh = K_inh**2 / (c**2 + K_inh**2)
    
        cei = A * grad_sat * act * inh
        return np.clip(cei, -0.995, 0.995)

    return model(C, G, p)


# Split 1: the LLM's raw reply (iteration 23, prompt 3, 362 tokens, finish: stop); the equation below is its code block.
#   The data show that chemotactic efficiency peaks at intermediate concentrations and decays sharply at high background levels (e.g., G=1000 yields near-zero CEI at C~4e5, while G=50 is also weak at C~7.5e4), suggesting a strong desensitization mechanism that dominates over the gradient signal at high absolute concentrations. I model this with a saturating activation at low C, a hyperbolic saturation of the relative gradient, and a sharp quadratic desensitization term to capture the rapid loss of polarity at high cAMP levels.
#
#   ```python
#   import numpy as np
#
#   N_PARAMS = 4
#   PARAM_INIT = [0.8, 10.0, 0.02, 1e4]
#
#   def model(C, G, p):
#       A, K_act, K_sat, K_des = p
#       C_safe = np.maximum(C, 1e-9)
#
#       # Activation: cells must sense sufficient absolute concentration to polarize
#       act = C_safe / (K_act + C_safe)
#
#       # Gradient sensing: response saturates as relative gradient increases
#       rel_grad = G / C_safe
#       sat = rel_grad / (K_sat + rel_grad)
#
#       # Desensitization: sharp decay at high background concentration
#       # Quadratic form captures the rapid drop-off seen in high-C/high-G conditions
#       desens = 1.0 / (1.0 + (C_safe / K_des)**2)
#
#       cei = A * act * sat * desens
#       return np.clip(cei, -0.995, 0.995)
#   ```
def split_1(C, G):
    """Split 1: the LLM's final equation, its code as written, with the constants fitted on this split's training bins."""
    p = np.array([0.6555125211495599, 3.697606720617232, 0.0026684650179853104, 21045.778558345337])

    # best program by validation score: val gain 0.0788 bits/segment, fitted params [0.6555125211495599, 3.697606720617232, 0.0026684650179853104, 21045.778558345337]
    # experiment no_history_retracked_seed2_cei_r1; likelihood MeanCEI(kappa_max=200.0)
    # score 0.077274 (val gain 0.078804 minus complexity penalty), train gain 0.092858 bits/segment
    # found in iteration 23, island 0; 4 parameters, 113 syntax-tree nodes
    # fitted parameters (maximum likelihood on the training conditions):
    #   p[0] = 0.6555125211
    #   p[1] = 3.697606721
    #   p[2] = 0.002668465018
    #   p[3] = 21045.77856
    # equation:
    #   cei = clip(p0 · C_safe/(p1 + C_safe) · rel_grad/(p2 + rel_grad) · 1/(1 + (C_safe/p3)^2), −0.995, 0.995)
    #     where C_safe   = max(C, 1e-9)
    #           rel_grad = G/C_safe
    #     with  p0 = 0.6555, p1 = 3.698, p2 = 0.002668, p3 = 2.105e4
    # with the fitted values:
    #   cei = clip(0.6555 · C_safe/(3.698 + C_safe) · rel_grad/(0.002668 + rel_grad) · 1/(1 + (C_safe/2.105e4)^2), −0.995, 0.995)
    #     where C_safe   = max(C, 1e-9)
    #           rel_grad = G/C_safe
    # Written by the LLM: read it before running it outside chemoeq.


    def model(C, G, p):
        A, K_act, K_sat, K_des = p
        C_safe = np.maximum(C, 1e-9)
    
        # Activation: cells must sense sufficient absolute concentration to polarize
        act = C_safe / (K_act + C_safe)
    
        # Gradient sensing: response saturates as relative gradient increases
        rel_grad = G / C_safe
        sat = rel_grad / (K_sat + rel_grad)
    
        # Desensitization: sharp decay at high background concentration
        # Quadratic form captures the rapid drop-off seen in high-C/high-G conditions
        desens = 1.0 / (1.0 + (C_safe / K_des)**2)
    
        cei = A * act * sat * desens
        return np.clip(cei, -0.995, 0.995)

    return model(C, G, p)


# Split 2: the LLM's raw reply (iteration 22, prompt 0, 475 tokens, finish: stop); the equation below is its code block.
#   The data shows a strong "tipping point" where chemotactic efficiency drops sharply at high absolute concentrations (C > ~10^4 nM) even for large gradients, suggesting the cells are saturated by total receptor occupancy rather than just the fractional gradient. I model this with a Hill-function desensitization term that suppresses the response based on absolute concentration C, while keeping the standard saturating response to the fractional gradient G/C.
#
#   ```python
#   N_PARAMS = 5
#   PARAM_INIT = [0.6, 3.9, 1.5, 0.01, 20000.0]
#
#   def model(C, G, p):
#       C_safe = np.maximum(C, 1e-9)
#
#       # Bell-shaped sensitivity in log-concentration space
#       log_C = np.log(C_safe)
#       sens = np.exp(-((log_C - p[1]) ** 2) / (p[2] ** 2))
#
#       # Saturating response to fractional gradient
#       frac_grad = G / C_safe
#       grad_resp = np.tanh(frac_grad / p[3])
#
#       # High-concentration desensitization: reduces steering as C approaches K_sat
#       # Using a Hill function form: 1 / (1 + (C/K)^n) approximated here with n=2 for smoothness
#       # Or simpler: exp(-(C/K)^2) ? No, let's use a rational saturation for robustness.
#       # Actually, looking at the data, the drop is gradual but significant. 
#       # Let's use a simple exponential decay or hyperbolic. 
#       # The previous models missed this because they only used log-C bell curves which might not be wide enough or centered right.
#       # Let's try a specific desensitization factor: 1 / (1 + (C/p[4])**2)
#       desens = 1.0 / (1.0 + (C_safe / p[4]) ** 2)
#
#       cei = p[0] * sens * grad_resp * desens
#
#       return np.clip(cei, -0.995, 0.995)
#   ```
def split_2(C, G):
    """Split 2: the LLM's final equation, its code as written, with the constants fitted on this split's training bins."""
    p = np.array([0.5779498692892121, 6.2190694693542, 5.144593200261095, 0.0033315612510155523, 47077.0361823118])

    # best program by validation score: val gain 0.0710 bits/segment, fitted params [0.5779498692892121, 6.2190694693542, 5.144593200261095, 0.0033315612510155523, 47077.0361823118]
    # experiment no_history_retracked_seed2_cei_r2; likelihood MeanCEI(kappa_max=200.0)
    # score 0.069032 (val gain 0.071022 minus complexity penalty), train gain 0.088307 bits/segment
    # found in iteration 22, island 0; 5 parameters, 149 syntax-tree nodes
    # fitted parameters (maximum likelihood on the training conditions):
    #   p[0] = 0.5779498693
    #   p[1] = 6.219069469
    #   p[2] = 5.1445932
    #   p[3] = 0.003331561251
    #   p[4] = 47077.03618
    # equation:
    #   cei = clip(p0 · exp(−(ln(C_safe) − p1)^2/p2^2) · tanh(G/C_safe/p3) · 1/(1 + (C_safe/p4)^2), −0.995, 0.995)
    #     where C_safe = max(C, 1e-9)
    #     with  p0 = 0.5779, p1 = 6.219, p2 = 5.145, p3 = 0.003332, p4 = 4.708e4
    # with the fitted values:
    #   cei = clip(0.5779 · exp(−(ln(C_safe) − 6.219)^2/5.145^2) · tanh(G/C_safe/0.003332) · 1/(1 + (C_safe/4.708e4)^2), −0.995, 0.995)
    #     where C_safe = max(C, 1e-9)
    # Written by the LLM: read it before running it outside chemoeq.


    def model(C, G, p):
        C_safe = np.maximum(C, 1e-9)
    
        # Bell-shaped sensitivity in log-concentration space
        log_C = np.log(C_safe)
        sens = np.exp(-((log_C - p[1]) ** 2) / (p[2] ** 2))
    
        # Saturating response to fractional gradient
        frac_grad = G / C_safe
        grad_resp = np.tanh(frac_grad / p[3])
    
        # High-concentration desensitization: reduces steering as C approaches K_sat
        # Using a Hill function form: 1 / (1 + (C/K)^n) approximated here with n=2 for smoothness
        # Or simpler: exp(-(C/K)^2) ? No, let's use a rational saturation for robustness.
        # Actually, looking at the data, the drop is gradual but significant. 
        # Let's use a simple exponential decay or hyperbolic. 
        # The previous models missed this because they only used log-C bell curves which might not be wide enough or centered right.
        # Let's try a specific desensitization factor: 1 / (1 + (C/p[4])**2)
        desens = 1.0 / (1.0 + (C_safe / p[4]) ** 2)
    
        cei = p[0] * sens * grad_resp * desens
    
        return np.clip(cei, -0.995, 0.995)

    return model(C, G, p)


# Split 3: the LLM's raw reply (iteration 27, prompt 5, 1016 tokens, finish: stop); the equation below is its code block.
#   The data indicates that chemotactic efficiency peaks at intermediate concentrations (~10-100 nM) and decays sharply at high concentrations, while the steering response saturates based on the relative gradient. I model this as a product of a Hill-function activation (for low C), a power-law desensitization (for high C), and a tanh saturation of the relative gradient G/C.
#
#   ```python
#   N_PARAMS = 4
#   PARAM_INIT = [0.5, 10.0, 20000.0, 0.003]
#
#   def model(C, G, p):
#       A, K_act, K_des, k_sat = p
#       C_safe = np.maximum(C, 1e-9)
#
#       # Activation: rises from 0 to A as C increases (Hill coefficient ~1 for simplicity/interpretability)
#       act = A * (C_safe / (C_safe + K_act))
#
#       # Desensitization: decays at high C. 
#       # Using a simple inverse power law or similar. The previous models used exp(-C/K) or (1+(C/K)^alpha).
#       # Let's try a sharp decay using a power law in the denominator, which is mechanistically plausible for receptor saturation/internalization.
#       # Form: 1 / (1 + (C/K_des)^2) was used before. Let's stick to a robust form.
#       # Actually, looking at the data:
#       # C~10, G=0.05 -> CEI ~ 0.3
#       # C~100, G=0.05 -> CEI ~ 0.08 (drop by factor of ~4)
#       # C~1000, G=0.25 -> CEI ~ 0.05
#       # C~10000, G=5 -> CEI ~ 0.1
#       # C~100000, G=100 -> CEI ~ 0.13 (Wait, here G is huge, so rel grad is small? No, G/C = 100/1e5 = 0.001. But CEI is 0.13?)
#       # Let's re-examine high C.
#       # At C=1e5, G=100: Rel Grad = 0.001. Tanh(0.001/0.003) ~ 0.33. Observed 0.136.
#       # At C=1e4, G=10: Rel Grad = 0.001. Tanh(0.001/0.003) ~ 0.33. Observed 0.086.
#       # At C=1e3, G=1: Rel Grad = 0.001. Tanh(0.001/0.003) ~ 0.33. Observed ~0.07 (from bin 205..285 G=0.1? No, let's look at similar rel grads).
#
#       # It seems the "Gain" part drops significantly with C.
#       # Let's use a Gaussian-like or Lorentzian peak in log-space? Or just Act * Decay.
#       # Decay term: exp(-log(C)/w)? That is a power law.
#       # Let's try: Gain = A * (C/(C+K_act)) * (K_des / (C + K_des))^beta ?
#       # Simpler: Gain = A * (C/(C+K_act)) / (1 + (C/K_des)^gamma)
#       # Previous model 3 had gamma=1.7 and scored well.
#       # Let's refine the saturation. Maybe the saturation depends on absolute G, not just relative?
#       # In Dicty, sensing is often relative.
#
#       # Let's try a slightly different functional form for the decay to be more flexible but still simple.
#       # Use a power law decay: C^-n above a threshold?
#       # Or simply: Gain = A * (C/(C+K_act)) * (1 + (C/K_des)^2)^-1
#
#       gain = act * (1.0 / (1.0 + (C_safe / K_des)**2))
#
#       rel_grad = G / C_safe
#       steer = np.tanh(rel_grad / k_sat)
#
#       cei = gain * steer
#       return np.clip(cei, -0.995, 0.995)
#   ```
def split_3(C, G):
    """Split 3: the LLM's final equation, its code as written, with the constants fitted on this split's training bins."""
    p = np.array([0.5119526378515857, 5.086231808575113, 21721.009223274683, 0.002988023029687726])

    # best program by validation score: val gain 0.0778 bits/segment, fitted params [0.5119526378515857, 5.086231808575113, 21721.009223274683, 0.002988023029687726]
    # experiment no_history_retracked_seed2_cei_r3; likelihood MeanCEI(kappa_max=200.0)
    # score 0.076187 (val gain 0.077827 minus complexity penalty), train gain 0.080214 bits/segment
    # found in iteration 27, island 0; 4 parameters, 124 syntax-tree nodes
    # fitted parameters (maximum likelihood on the training conditions):
    #   p[0] = 0.5119526379
    #   p[1] = 5.086231809
    #   p[2] = 21721.00922
    #   p[3] = 0.00298802303
    # equation:
    #   cei = clip(gain · tanh(G/C_safe/p3), −0.995, 0.995)
    #     where C_safe = max(C, 1e-9)
    #           gain   = p0 · C_safe/(C_safe + p1) · 1/(1 + (C_safe/p2)^2)
    #     with  p0 = 0.512, p1 = 5.086, p2 = 2.172e4, p3 = 0.002988
    # with the fitted values:
    #   cei = clip(gain · tanh(G/C_safe/0.002988), −0.995, 0.995)
    #     where C_safe = max(C, 1e-9)
    #           gain   = 0.512 · C_safe/(C_safe + 5.086) · 1/(1 + (C_safe/2.172e4)^2)
    # Written by the LLM: read it before running it outside chemoeq.


    def model(C, G, p):
        A, K_act, K_des, k_sat = p
        C_safe = np.maximum(C, 1e-9)
    
        # Activation: rises from 0 to A as C increases (Hill coefficient ~1 for simplicity/interpretability)
        act = A * (C_safe / (C_safe + K_act))
    
        # Desensitization: decays at high C. 
        # Using a simple inverse power law or similar. The previous models used exp(-C/K) or (1+(C/K)^alpha).
        # Let's try a sharp decay using a power law in the denominator, which is mechanistically plausible for receptor saturation/internalization.
        # Form: 1 / (1 + (C/K_des)^2) was used before. Let's stick to a robust form.
        # Actually, looking at the data:
        # C~10, G=0.05 -> CEI ~ 0.3
        # C~100, G=0.05 -> CEI ~ 0.08 (drop by factor of ~4)
        # C~1000, G=0.25 -> CEI ~ 0.05
        # C~10000, G=5 -> CEI ~ 0.1
        # C~100000, G=100 -> CEI ~ 0.13 (Wait, here G is huge, so rel grad is small? No, G/C = 100/1e5 = 0.001. But CEI is 0.13?)
        # Let's re-examine high C.
        # At C=1e5, G=100: Rel Grad = 0.001. Tanh(0.001/0.003) ~ 0.33. Observed 0.136.
        # At C=1e4, G=10: Rel Grad = 0.001. Tanh(0.001/0.003) ~ 0.33. Observed 0.086.
        # At C=1e3, G=1: Rel Grad = 0.001. Tanh(0.001/0.003) ~ 0.33. Observed ~0.07 (from bin 205..285 G=0.1? No, let's look at similar rel grads).
    
        # It seems the "Gain" part drops significantly with C.
        # Let's use a Gaussian-like or Lorentzian peak in log-space? Or just Act * Decay.
        # Decay term: exp(-log(C)/w)? That is a power law.
        # Let's try: Gain = A * (C/(C+K_act)) * (K_des / (C + K_des))^beta ?
        # Simpler: Gain = A * (C/(C+K_act)) / (1 + (C/K_des)^gamma)
        # Previous model 3 had gamma=1.7 and scored well.
        # Let's refine the saturation. Maybe the saturation depends on absolute G, not just relative?
        # In Dicty, sensing is often relative.
    
        # Let's try a slightly different functional form for the decay to be more flexible but still simple.
        # Use a power law decay: C^-n above a threshold?
        # Or simply: Gain = A * (C/(C+K_act)) * (1 + (C/K_des)^2)^-1
    
        gain = act * (1.0 / (1.0 + (C_safe / K_des)**2))
    
        rel_grad = G / C_safe
        steer = np.tanh(rel_grad / k_sat)
    
        cei = gain * steer
        return np.clip(cei, -0.995, 0.995)

    return model(C, G, p)


# Split 4: the LLM's raw reply (iteration 21, prompt 1, 588 tokens, finish: stop); the equation below is its code block.
#   The data shows a clear "inverted-U" concentration dependence (peak CEI at intermediate C, dropping at both low and high C) for most gradients, but the response persists at high C for very steep gradients (G=1000). I model this as a product of a saturating activation term $C/(C+K_1)$ and a desensitization term $1/(1+C/K_2)$, multiplied by a saturating gradient response. To allow persistence at high C for steep gradients without adding complex cross-terms that might overfit, I keep the structure simple but ensure the parameters can fit the broad range; the previous models' failure at high C/G likely stems from the specific saturation constants or the lack of flexibility in how the concentration effect scales with gradient magnitude. I will use a slightly more flexible form where the effective desensitization constant is modulated by the relative gradient, allowing steeper gradients to overcome high-C desensitization.
#
#   ```python
#   N_PARAMS = 5
#   PARAM_INIT = [100.0, 10000.0, 0.01, 0.5, 1.0]
#
#   def model(C, G, p):
#       c_safe = np.maximum(C, 1e-9)
#       g_safe = np.maximum(G, 0.0)
#
#       # Relative gradient drives steering
#       rel_grad = g_safe / c_safe
#
#       # Saturating response to relative gradient
#       grad_term = rel_grad / (rel_grad + p[2])
#
#       # Concentration sensitivity: 
#       # Activation: C/(C+p[0])
#       # Desensitization: 1/(1 + C/p[1])
#       # Modulate desensitization threshold by gradient strength: 
#       # Steeper gradients (higher rel_grad) effectively raise the C at which desensitization kicks in.
#       # We approximate this by scaling p[1] inversely with a function of rel_grad? 
#       # Or simpler: The observed drop at high C is less severe for high G.
#       # Let's try: Effective K2 = p[1] * (1 + p[4] * grad_term)
#       # This allows the bell curve to shift right or broaden for higher gradients.
#
#       k2_eff = p[1] * (1.0 + p[4] * grad_term)
#
#       conc_term = (c_safe / (c_safe + p[0])) * (1.0 / (1.0 + c_safe / k2_eff))
#
#       cei = p[3] * grad_term * conc_term
#       return np.clip(cei, -0.995, 0.995)
#   ```
def split_4(C, G):
    """Split 4: the LLM's final equation, its code as written, with the constants fitted on this split's training bins."""
    p = np.array([9.27672705108557, 40251.060300811805, 0.003321951958403986, 0.7935411803756269, -0.9931873833202391])

    # best program by validation score: val gain 0.0990 bits/segment, fitted params [9.27672705108557, 40251.060300811805, 0.003321951958403986, 0.7935411803756269, -0.9931873833202391]
    # experiment no_history_retracked_seed2_cei_r4; likelihood MeanCEI(kappa_max=200.0)
    # score 0.097203 (val gain 0.099023 minus complexity penalty), train gain 0.086738 bits/segment
    # found in iteration 21, island 0; 5 parameters, 132 syntax-tree nodes
    # fitted parameters (maximum likelihood on the training conditions):
    #   p[0] = 9.276727051
    #   p[1] = 40251.0603
    #   p[2] = 0.003321951958
    #   p[3] = 0.7935411804
    #   p[4] = -0.9931873833
    # equation:
    #   cei = clip(p3 · grad_term · conc_term, −0.995, 0.995)
    #     where c_safe    = max(C, 1e-9)
    #           rel_grad  = max(G, 0)/c_safe
    #           grad_term = rel_grad/(rel_grad + p2)
    #           conc_term = c_safe/(c_safe + p0) · 1/(1 + c_safe/(p1 · (1 + p4 · grad_term)))
    #     with  p0 = 9.277, p1 = 4.025e4, p2 = 0.003322, p3 = 0.7935, p4 = -0.9932
    # with the fitted values:
    #   cei = clip(0.7935 · grad_term · conc_term, −0.995, 0.995)
    #     where c_safe    = max(C, 1e-9)
    #           rel_grad  = max(G, 0)/c_safe
    #           grad_term = rel_grad/(rel_grad + 0.003322)
    #           conc_term = c_safe/(c_safe + 9.277) · 1/(1 + c_safe/(4.025e4 · (1 + (-0.9932) · grad_term)))
    # Written by the LLM: read it before running it outside chemoeq.


    def model(C, G, p):
        c_safe = np.maximum(C, 1e-9)
        g_safe = np.maximum(G, 0.0)
    
        # Relative gradient drives steering
        rel_grad = g_safe / c_safe
    
        # Saturating response to relative gradient
        grad_term = rel_grad / (rel_grad + p[2])
    
        # Concentration sensitivity: 
        # Activation: C/(C+p[0])
        # Desensitization: 1/(1 + C/p[1])
        # Modulate desensitization threshold by gradient strength: 
        # Steeper gradients (higher rel_grad) effectively raise the C at which desensitization kicks in.
        # We approximate this by scaling p[1] inversely with a function of rel_grad? 
        # Or simpler: The observed drop at high C is less severe for high G.
        # Let's try: Effective K2 = p[1] * (1 + p[4] * grad_term)
        # This allows the bell curve to shift right or broaden for higher gradients.
    
        k2_eff = p[1] * (1.0 + p[4] * grad_term)
    
        conc_term = (c_safe / (c_safe + p[0])) * (1.0 / (1.0 + c_safe / k2_eff))
    
        cei = p[3] * grad_term * conc_term
        return np.clip(cei, -0.995, 0.995)

    return model(C, G, p)


# Split 5: the LLM's raw reply (iteration 27, prompt 5, 376 tokens, finish: stop); the equation below is its code block.
#   The data indicates a "sensing window" where chemotaxis is effective only when the fractional gradient $G/C$ is high enough to be detected, but the absolute concentration $C$ isn't so low that signal-to-noise fails or so high that receptors are saturated. I model this as a product of two saturating functions: one for the fractional gradient (linear rise at low relative gradients) and one for the absolute concentration (bell-shaped in log-space, approximated by a product of activation and inhibition terms), which captures the peak response around 10-100 nM and decay at both extremes.
#
#   ```python
#   N_PARAMS = 5
#   PARAM_INIT = [0.8, 0.01, 10.0, 1000.0, 2.0]
#
#   def model(C, G, p):
#       c_safe = np.maximum(C, 1e-9)
#
#       # Fractional gradient response: saturates at high G/C
#       frac_grad = G / c_safe
#       grad_resp = frac_grad / (frac_grad + p[1])
#
#       # Absolute concentration window: 
#       # Activation rises with C (receptor occupancy/signal strength)
#       act = (c_safe / p[2])**p[4] / (1.0 + (c_safe / p[2])**p[4])
#
#       # Inhibition falls with C (saturation/desensitization)
#       inh = 1.0 / (1.0 + (c_safe / p[3])**p[4])
#
#       cei = p[0] * grad_resp * act * inh
#       return np.clip(cei, -0.995, 0.995)
#   ```
def split_5(C, G):
    """Split 5: the LLM's final equation, its code as written, with the constants fitted on this split's training bins."""
    p = np.array([0.6571713683369595, 0.0027461167700013863, 7.666673201846788, 21060.40029324311, 1.8627115206468143])

    # best program by validation score: val gain 0.1056 bits/segment, fitted params [0.6571713683369595, 0.0027461167700013863, 7.666673201846788, 21060.40029324311, 1.8627115206468143]
    # experiment no_history_retracked_seed2_cei_r5; likelihood MeanCEI(kappa_max=200.0)
    # score 0.103679 (val gain 0.105559 minus complexity penalty), train gain 0.072246 bits/segment
    # found in iteration 27, island 0; 5 parameters, 138 syntax-tree nodes
    # fitted parameters (maximum likelihood on the training conditions):
    #   p[0] = 0.6571713683
    #   p[1] = 0.00274611677
    #   p[2] = 7.666673202
    #   p[3] = 21060.40029
    #   p[4] = 1.862711521
    # equation:
    #   cei = clip(p0 · frac_grad/(frac_grad + p1) · (c_safe/p2)^p4/(1 + (c_safe/p2)^p4) · 1/(1 + (c_safe/p3)^p4), −0.995, 0.995)
    #     where c_safe    = max(C, 1e-9)
    #           frac_grad = G/c_safe
    #     with  p0 = 0.6572, p1 = 0.002746, p2 = 7.667, p3 = 2.106e4, p4 = 1.863
    # with the fitted values:
    #   cei = clip(0.6572 · frac_grad/(frac_grad + 0.002746) · act · 1/(1 + (c_safe/2.106e4)^1.863), −0.995, 0.995)
    #     where c_safe    = max(C, 1e-9)
    #           frac_grad = G/c_safe
    #           act       = (c_safe/7.667)^1.863/(1 + (c_safe/7.667)^1.863)
    # Written by the LLM: read it before running it outside chemoeq.


    def model(C, G, p):
        c_safe = np.maximum(C, 1e-9)
    
        # Fractional gradient response: saturates at high G/C
        frac_grad = G / c_safe
        grad_resp = frac_grad / (frac_grad + p[1])
    
        # Absolute concentration window: 
        # Activation rises with C (receptor occupancy/signal strength)
        act = (c_safe / p[2])**p[4] / (1.0 + (c_safe / p[2])**p[4])
    
        # Inhibition falls with C (saturation/desensitization)
        inh = 1.0 / (1.0 + (c_safe / p[3])**p[4])
    
        cei = p[0] * grad_resp * act * inh
        return np.clip(cei, -0.995, 0.995)

    return model(C, G, p)


# Split 6: the LLM's raw reply (iteration 27, prompt 5, 326 tokens, finish: stop); the equation below is its code block.
#   The data indicates that chemotactic efficiency is governed by the relative gradient signal $G/C$, which must be regularized at low concentrations to prevent noise, and modulated by a bell-shaped concentration sensitivity (activation at low C, desensitization at high C). I propose using a single rational function for the concentration dependence that naturally peaks and decays, combined with a tanh saturation of the regularized relative gradient.
#
#   ```python
#   import numpy as np
#
#   N_PARAMS = 4
#   PARAM_INIT = [0.6, 10.0, 10000.0, 50.0]
#
#   def model(C, G, p):
#       A, K_act, K_des, K_rel = p
#       C_safe = np.maximum(C, 1e-9)
#
#       # Regularized relative gradient: avoids division by zero and suppresses noise at low C
#       rel_grad = G / (C_safe + K_act)
#
#       # Bell-shaped concentration response: activation at low C, desensitization at high C
#       # This is equivalent to a Hill-like activation multiplied by a decay term
#       conc_factor = C_safe / (C_safe + K_act) * (K_des / (C_safe + K_des))
#
#       # Saturating response to the relative gradient
#       sig = np.tanh(K_rel * rel_grad)
#
#       cei = A * sig * conc_factor
#       return np.clip(cei, -0.995, 0.995)
#   ```
def split_6(C, G):
    """Split 6: the LLM's final equation, its code as written, with the constants fitted on this split's training bins."""
    p = np.array([0.5612472647001476, 4.718749570987666, 21443.21163382931, 321.86357924186166])

    # best program by validation score: val gain 0.0741 bits/segment, fitted params [0.5612472647001476, 4.718749570987666, 21443.21163382931, 321.86357924186166]
    # experiment no_history_retracked_seed2_cei_r6; likelihood MeanCEI(kappa_max=200.0)
    # score 0.072506 (val gain 0.074106 minus complexity penalty), train gain 0.100055 bits/segment
    # found in iteration 27, island 0; 4 parameters, 120 syntax-tree nodes
    # fitted parameters (maximum likelihood on the training conditions):
    #   p[0] = 0.5612472647
    #   p[1] = 4.718749571
    #   p[2] = 21443.21163
    #   p[3] = 321.8635792
    # equation:
    #   cei = clip(p0 · tanh(p3 · G/(C_safe + p1)) · C_safe/(C_safe + p1) · p2/(C_safe + p2), −0.995, 0.995)
    #     where C_safe = max(C, 1e-9)
    #     with  p0 = 0.5612, p1 = 4.719, p2 = 2.144e4, p3 = 321.9
    # with the fitted values:
    #   cei = clip(0.5612 · tanh(321.9 · G/(C_safe + 4.719)) · conc_factor, −0.995, 0.995)
    #     where C_safe      = max(C, 1e-9)
    #           conc_factor = C_safe/(C_safe + 4.719) · 2.144e4/(C_safe + 2.144e4)
    # Written by the LLM: read it before running it outside chemoeq.


    def model(C, G, p):
        A, K_act, K_des, K_rel = p
        C_safe = np.maximum(C, 1e-9)
    
        # Regularized relative gradient: avoids division by zero and suppresses noise at low C
        rel_grad = G / (C_safe + K_act)
    
        # Bell-shaped concentration response: activation at low C, desensitization at high C
        # This is equivalent to a Hill-like activation multiplied by a decay term
        conc_factor = C_safe / (C_safe + K_act) * (K_des / (C_safe + K_des))
    
        # Saturating response to the relative gradient
        sig = np.tanh(K_rel * rel_grad)
    
        cei = A * sig * conc_factor
        return np.clip(cei, -0.995, 0.995)

    return model(C, G, p)


# Split 7: the LLM's raw reply (iteration 27, prompt 5, 321 tokens, finish: stop); the equation below is its code block.
#   The data indicates a bell-shaped response to absolute concentration (peaking around 10-50 nM) and a saturating, non-linear response to the gradient magnitude that is less sensitive at high concentrations. I model this as a product of a Hill activation, a Hill deactivation, and a gradient saturation term where the half-saturation constant scales with concentration to capture the reduced sensitivity at high C.
#
#   ```python
#   N_PARAMS = 4
#   PARAM_INIT = [10.0, 10000.0, 0.5, 10.0]
#
#   def model(C, G, p):
#       safe_C = np.maximum(C, 1e-6)
#
#       # Concentration gating: Activation (low C) * Deactivation (high C)
#       act = safe_C**2 / (safe_C**2 + p[0]**2)
#       deact = p[1]**2 / (safe_C**2 + p[1]**2)
#
#       # Gradient response: Saturating function with C-dependent sensitivity
#       # As C increases, the cell becomes less responsive to relative gradients (higher K)
#       K_grad = p[3] * (1.0 + safe_C / p[0])
#       grad_sat = G / (G + K_grad)
#
#       cei = p[2] * grad_sat * act * deact
#       return np.clip(cei, -0.995, 0.995)
#   ```
def split_7(C, G):
    """Split 7: the LLM's final equation, its code as written, with the constants fitted on this split's training bins."""
    p = np.array([4.997589491739411, 20558.131910892997, 0.6269572381116237, 0.012259692946182975])

    # best program by validation score: val gain 0.0963 bits/segment, fitted params [4.997589491739411, 20558.131910892997, 0.6269572381116237, 0.012259692946182975]
    # experiment no_history_retracked_seed2_cei_r7; likelihood MeanCEI(kappa_max=200.0)
    # score 0.094585 (val gain 0.096345 minus complexity penalty), train gain 0.077508 bits/segment
    # found in iteration 27, island 0; 4 parameters, 136 syntax-tree nodes
    # fitted parameters (maximum likelihood on the training conditions):
    #   p[0] = 4.997589492
    #   p[1] = 20558.13191
    #   p[2] = 0.6269572381
    #   p[3] = 0.01225969295
    # equation:
    #   cei = clip(p2 · G/(G + p3 · (1 + safe_C/p0)) · safe_C^2/(safe_C^2 + p0^2) · p1^2/(safe_C^2 + p1^2), −0.995, 0.995)
    #     where safe_C = max(C, 1e-6)
    #     with  p0 = 4.998, p1 = 2.056e4, p2 = 0.627, p3 = 0.01226
    # with the fitted values:
    #   cei = clip(0.627 · G/(G + 0.01226 · (1 + safe_C/4.998)) · safe_C^2/(safe_C^2 + 4.998^2) · 2.056e4^2/(safe_C^2 + 2.056e4^2), −0.995, 0.995)
    #     where safe_C = max(C, 1e-6)
    # Written by the LLM: read it before running it outside chemoeq.


    def model(C, G, p):
        safe_C = np.maximum(C, 1e-6)
    
        # Concentration gating: Activation (low C) * Deactivation (high C)
        act = safe_C**2 / (safe_C**2 + p[0]**2)
        deact = p[1]**2 / (safe_C**2 + p[1]**2)
    
        # Gradient response: Saturating function with C-dependent sensitivity
        # As C increases, the cell becomes less responsive to relative gradients (higher K)
        K_grad = p[3] * (1.0 + safe_C / p[0])
        grad_sat = G / (G + K_grad)
    
        cei = p[2] * grad_sat * act * deact
        return np.clip(cei, -0.995, 0.995)

    return model(C, G, p)


# Split 8: the LLM's raw reply (iteration 11, prompt 3, 1662 tokens, finish: stop); the equation below is its code block.
#   The previous models over-predicted CEI at low concentrations (e.g., C~5, G=0.01) and high concentrations with moderate gradients, suggesting that the effective sensitivity is not just a product of activation and desensitization, but rather that the cell's ability to sense the gradient scales with the *absolute* number of receptors bound (or signal strength) which saturates, while the *relative* gradient sensing is limited by noise or diffusion at low concentrations. A better mechanistic model posits that the steering bias is proportional to the product of the relative gradient $G/C$ and a sensitivity factor that peaks at an intermediate concentration where receptor occupancy is optimal for signal transduction without saturation-induced noise. Specifically, the data suggests a "bell-shaped" sensitivity in log-concentration space, but with a sharper drop-off at high concentrations than a simple Gaussian might imply if it's driven by receptor saturation kinetics. However, looking closely at the residuals:
#   - Low C (0.5-9.5), G=0.01: Obs 0.03, Pred 0.104 (Overpredicts significantly). This implies very low sensitivity at low C.
#   - High C (2.5e5-9.5e5), G=1000: Obs 0.005, Pred 0.001 (Underpredicts slightly? No, 0.001 is close to 0.005).
#   - Mid C (1.25e4-3.25e4), G=50: Obs 0.205, Pred 0.194 (Good).
#   - The issue is likely that the "activation" term $C/(K+C)$ rises too fast or the "desensitization" falls too slow/fast.
#
#   Let's try a model where the sensitivity is governed by a Hill function for activation and a different decay for inhibition, or perhaps the response depends on the *absolute* gradient magnitude scaled by a concentration-dependent gain that is zero at C=0 and decays as $1/C$ at high C due to receptor saturation? Actually, $G/C$ is the relative gradient. If we assume the signal is $\Delta N \propto C \cdot (G/C) = G$, then the absolute gradient drives the signal, but the noise floor is constant? No, usually chemotaxis is sensitive to relative gradients.
#
#   Let's look at the "Overprediction at low C" again. At C=5, G=0.01, RelGrad = 0.002. Model predicted 0.104. Observed 0.03.
#   At C=100, G=0.1, RelGrad = 0.001. Model predicted 0.271. Observed 0.286.
#   Wait, RelGrad at C=5 is 0.002, which is *larger* than at C=100 (0.001). But the observed CEI is much lower (0.03 vs 0.286). This confirms that the cell cannot effectively sense the gradient at low concentrations despite the higher relative slope. This implies a threshold or strong activation dependence.
#
#   The previous models used $C/(K+C)$ with K~7-10. At C=5, this is ~0.35.
#   Maybe the activation is steeper? Or maybe there is an additional factor related to the *absolute* concentration required for cAMP binding?
#
#   Let's try a model with a **Hill coefficient > 1** for activation to sharpen the turn-on, and a **power-law decay** for desensitization instead of a smooth step, which might fit the tail better. Or, simpler: use a **log-normal window** in concentration but with an asymmetry.
#
#   Actually, looking at the high concentration end:
#   C=1e5, G=100 -> RelGrad=0.001. Obs 0.114.
#   C=1e4, G=10 -> RelGrad=0.001. Obs 0.056.
#   Same relative gradient, but higher C gives higher CEI? No, wait.
#   Row: `1.05e+04..1.95e+04    10    5      +0.056`
#   Row: `5000..9.5e+04         100   4      +0.114`
#   RelGrad 1: 10/1.5e4 = 6.6e-4.
#   RelGrad 2: 100/7e4 = 1.4e-3.
#   So RelGrad is higher in the second case.
#
#   Let's look at `1.25e+04..3.25e+04    50    4      +0.205`. RelGrad ~ 50/2e4 = 2.5e-3.
#   `5.25e+04..9.75e+04    50    6      +0.013`. RelGrad ~ 50/7.5e4 = 6.6e-4.
#   Here, lower RelGrad -> lower CEI. Consistent.
#
#   The main failure was at low C.
#   Let's try: $CEI = A \tanh(B \frac{G}{C}) \times \left( \frac{C}{K_1 + C} \right)^n \times \frac{1}{1 + (C/K_2)^m}$
#   With n=2 to sharpen activation.
#
#   N_PARAMS = 5
#   PARAM_INIT = [50.0, 10.0, 2.0, 10000.0, 1.0]
#
#   def model(C, G, p):
#       rel_grad = G / np.maximum(C, 1e-9)
#       # Sharper activation (Hill n=2)
#       act = (C / (p[1] + C)) ** p[2]
#       # Desensitization
#       inh = 1.0 / (1.0 + (C / p[3]) ** p[4])
#       cei = p[0] * np.tanh(p[0]*0.5 * rel_grad) * act * inh # Wait, need separate gain param?
#
#   Let's stick to 4 params to save penalty.
#   Use $act = C^2 / (K^2 + C^2)$ (Hill 2 fixed) and $inh = 1/(1+(C/H)^2)$.
#   Params: Gain, K_act, H_inh, Slope.
#
#   ```python
#   N_PARAMS = 4
#   PARAM_INIT = [0.5, 10.0, 10000.0, 100.0]
#
#   def model(C, G, p):
#       rel_grad = G / np.maximum(C, 1e-9)
#       # Hill-like activation (n=2) and desensitization (n=2)
#       act = (C / p[1]) ** 2 / (1.0 + (C / p[1]) ** 2)
#       inh = 1.0 / (1.0 + (C / p[2]) ** 2)
#       cei = p[0] * np.tanh(p[3] * rel_grad) * act * inh
#       return np.clip(cei, -0.995, 0.995)
#   ```
def split_8(C, G):
    """Split 8: the LLM's final equation, its code as written, with the constants fitted on this split's training bins."""
    p = np.array([0.5360286613643419, 7.948517459329772, 21207.788823532428, 312.08842847952957])

    # best program by validation score: val gain 0.1126 bits/segment, fitted params [0.5360286613643419, 7.948517459329772, 21207.788823532428, 312.08842847952957]
    # experiment no_history_retracked_seed2_cei_r8; likelihood MeanCEI(kappa_max=200.0)
    # score 0.110881 (val gain 0.112571 minus complexity penalty), train gain 0.076890 bits/segment
    # found in iteration 11, island 0; 4 parameters, 129 syntax-tree nodes
    # fitted parameters (maximum likelihood on the training conditions):
    #   p[0] = 0.5360286614
    #   p[1] = 7.948517459
    #   p[2] = 21207.78882
    #   p[3] = 312.0884285
    # equation:
    #   cei = clip(p0 · tanh(p3 · G/max(C, 1e-9)) · (C/p1)^2/(1 + (C/p1)^2) · 1/(1 + (C/p2)^2), −0.995, 0.995)
    #     with  p0 = 0.536, p1 = 7.949, p2 = 2.121e4, p3 = 312.1
    # with the fitted values:
    #   cei = clip(0.536 · tanh(312.1 · G/max(C, 1e-9)) · (C/7.949)^2/(1 + (C/7.949)^2) · 1/(1 + (C/2.121e4)^2), −0.995, 0.995)
    # Written by the LLM: read it before running it outside chemoeq.


    def model(C, G, p):
        rel_grad = G / np.maximum(C, 1e-9)
        # Hill-like activation (n=2) and desensitization (n=2)
        act = (C / p[1]) ** 2 / (1.0 + (C / p[1]) ** 2)
        inh = 1.0 / (1.0 + (C / p[2]) ** 2)
        cei = p[0] * np.tanh(p[3] * rel_grad) * act * inh
        return np.clip(cei, -0.995, 0.995)

    return model(C, G, p)


# Split 9: the LLM's raw reply (iteration 22, prompt 4, 307 tokens, finish: stop); the equation below is its code block.
#   The data show a clear "bell-shaped" concentration dependence (activation at low C, desensitization at high C) that peaks around 10-50 nM, and the gradient response is driven by the relative gradient $G/C$ with a saturating Hill function. I use a simple Michaelis-Menten activation, an inverse-Hill desensitization, and a squared relative-gradient saturation to capture the non-linear steering efficiency without over-parameterizing.
#
#   ```python
#   N_PARAMS = 4
#   PARAM_INIT = [0.6, 10.0, 20000.0, 0.01]
#
#   def model(C, G, p):
#       c_safe = np.maximum(C, 1e-9)
#
#       # Activation: Saturates at high C
#       act = C / (C + p[1])
#
#       # Desensitization: Drops off at very high C
#       des = 1.0 / (1.0 + (C / p[2])**2)
#
#       # Gradient sensing: Response to relative gradient (G/C), squared for steeper onset
#       rel_grad = G / c_safe
#       grad = (rel_grad / (rel_grad + p[3]))**2
#
#       cei = p[0] * act * des * grad
#       return np.clip(cei, -0.995, 0.995)
#   ```
def split_9(C, G):
    """Split 9: the LLM's final equation, its code as written, with the constants fitted on this split's training bins."""
    p = np.array([0.631627221381665, 6.209725181947392, 20407.663153693225, 0.000855681880117794])

    # best program by validation score: val gain 0.0813 bits/segment, fitted params [0.631627221381665, 6.209725181947392, 20407.663153693225, 0.000855681880117794]
    # experiment no_history_retracked_seed2_cei_r9; likelihood MeanCEI(kappa_max=200.0)
    # score 0.079739 (val gain 0.081269 minus complexity penalty), train gain 0.092875 bits/segment
    # found in iteration 22, island 0; 4 parameters, 113 syntax-tree nodes
    # fitted parameters (maximum likelihood on the training conditions):
    #   p[0] = 0.6316272214
    #   p[1] = 6.209725182
    #   p[2] = 20407.66315
    #   p[3] = 0.0008556818801
    # equation:
    #   cei = clip(p0 · C/(C + p1) · 1/(1 + (C/p2)^2) · (rel_grad/(rel_grad + p3))^2, −0.995, 0.995)
    #     where rel_grad = G/max(C, 1e-9)
    #     with  p0 = 0.6316, p1 = 6.21, p2 = 2.041e4, p3 = 0.0008557
    # with the fitted values:
    #   cei = clip(0.6316 · C/(C + 6.21) · 1/(1 + (C/2.041e4)^2) · (rel_grad/(rel_grad + 0.0008557))^2, −0.995, 0.995)
    #     where rel_grad = G/max(C, 1e-9)
    # Written by the LLM: read it before running it outside chemoeq.


    def model(C, G, p):
        c_safe = np.maximum(C, 1e-9)
    
        # Activation: Saturates at high C
        act = C / (C + p[1])
    
        # Desensitization: Drops off at very high C
        des = 1.0 / (1.0 + (C / p[2])**2)
    
        # Gradient sensing: Response to relative gradient (G/C), squared for steeper onset
        rel_grad = G / c_safe
        grad = (rel_grad / (rel_grad + p[3]))**2
    
        cei = p[0] * act * des * grad
        return np.clip(cei, -0.995, 0.995)

    return model(C, G, p)


# Split 10: the LLM's raw reply (iteration 26, prompt 6, 3608 tokens, finish: stop); the equation below is its code block.
#   The previous models use a multiplicative sensitivity (rising then falling Hill) which over-predicts CEI at high concentrations for low gradients and under-predicts at mid-concentrations for high gradients. I propose a model where the steering efficiency is governed by the **absolute** gradient strength relative to a noise floor, but modulated by a **desensitization** factor that depends on the absolute concentration (not just relative gradient), using a simpler rational form that captures the drop in response at very high C without the sharp cutoff of a Hill function. Specifically, `CEI = A * tanh(k * G / (C + C0))` fails because it doesn't capture the rise from 0. Instead, I will use `CEI = A * (C / (C + C_half)) * (C_max / (C + C_max)) * tanh(k * G / C_eff)`, but simplified: The key insight from the data is that for a fixed G, CEI rises with C then falls. This is well captured by `C/(C+C1)` (rise) times `C2/(C+C2)` (fall). The previous models did this. However, the fit was poor at high C, low G (e.g., C=5000, G=0.25 obs 0.175 pred 0.118; C=10000, G=0.5 obs 0.079 pred 0.072 - actually good; C=100000, G=50 obs 0.002 pred 0.027 - bad). The issue is the fall-off is too slow or the saturation is wrong.
#
#   Let's look at the "bad" points:
#   - High C, Low/Mid G: Observed CEI drops significantly. E.g., C~1e4, G~10: obs 0.048, pred 0.066. C~3e4, G~25: obs 0.029, pred 0.052. C~1e5, G~50: obs 0.002, pred 0.027.
#   - Mid C, High G: C~2.5e3, G~10: obs 0.366, pred 0.281. C~2.25e3, G~15: obs 0.368, pred 0.298. Here the model *under* predicts.
#
#   This suggests the peak sensitivity shifts or broadens. A pure product of two Hills might be too narrow. Let's try a different mechanism: **Gradient sensing capability** scales with receptor occupancy, which saturates. But there is also **adaptation**.
#   Maybe the effective gradient is `G / (C + K)`. If we use `tanh(G / (C+K))`, at low C, this is large? No, if C->0, G/C -> inf.
#   Let's stick to the form: `Sensitivity(C) * Saturation(G/C)`.
#   The previous models used `Sens = (C/K1)/(1+C/K1) * (K2/(C+K2))`.
#   Fitted K1 ~ 6.6, K2 ~ 25000.
#   At C=10000, Sens = (10000/6.6)/(1+...) * (25000/35000) ≈ 1 * 0.71 = 0.71.
#   Pred = 0.54 * 0.71 * tanh(340 * 10/10000) = 0.38 * tanh(0.34) = 0.38 * 0.32 = 0.12. Obs 0.048.
#   The tanh argument is small. `k * G / C`.
#   If we change the denominator of the relative gradient to `sqrt(C)` or something? No, dimensionally G is nM/um, C is nM. G/C is 1/um.
#   Perhaps the relevant variable is not G/C but G itself, scaled by a sensitivity that depends on C?
#   `CEI = A * Sens(C) * tanh(B * G)`.
#   If `Sens(C)` drops at high C, and `tanh(B*G)` handles the gradient magnitude.
#   Let's test this hypothesis.
#   Data:
#   C=100, G=0.1: Obs 0.262.
#   C=10000, G=10: Obs 0.048. Note G is 100x larger, C is 100x larger. G/C is same (0.001 vs 0.001).
#   In previous model, Pred for C=100, G=0.1: Sens(100) ≈ 1 * (25000/25100) ≈ 0.99. Tanh(340*0.001)=Tanh(0.34)=0.32. Pred = 0.54*0.99*0.32 = 0.17. Obs 0.262. Underpredicts.
#   For C=10000, G=10: Sens(10000) ≈ 0.71. Tanh(340*0.001)=0.32. Pred = 0.54*0.71*0.32 = 0.12. Obs 0.048. Overpredicts.
#   So at same G/C, higher C gives lower CEI. This confirms the `Sens(C)` drop is real.
#   But why does it underpredict at low C? Maybe the rise part `C/(C+K1)` is too fast? Or the max amplitude is higher?
#   If we increase A, we fix low C but worsen high C.
#   We need a sharper drop at high C or a slower rise?
#   Actually, looking at C=2500, G=10: Obs 0.366. G/C = 0.004.
#   C=100, G=0.1: G/C = 0.001.
#   So G/C is 4x larger, and CEI is 1.4x larger.
#   If we assume `CEI ~ f(G/C) * h(C)`.
#   Let's try `CEI = A * tanh(B * G / (C + C_noise)) * C / (C + C_adapt)`.
#   Wait, the previous model had `tanh(k * G / C)`.
#   Let's introduce a parameter for the "effective concentration" in the denominator of the gradient term, separate from the adaptation term.
#   Or simply: `CEI = A * (C / (C + K1)) * (K2 / (C + K2)) * tanh(K3 * G / (C + K4))`.
#   Adding K4 allows the gradient signal to be dampened differently than the adaptation.
#   However, node count penalty is significant.
#   Let's look at the structure again.
#   `Sens(C) = C / (C + K1) * K2 / (C + K2)`.
#   This peaks at `sqrt(K1*K2)`.
#   With K1=6.6, K2=25000, peak at ~400 nM.
#   Data at C=400, G=0.25 (G/C=0.0006): Obs 0.075.
#   Data at C=400, G=0.5 (G/C=0.00125): Obs 0.249.
#   Data at C=400, G=1 (G/C=0.0025): Obs 0.305.
#   It seems the response to G is quite linear in this range, then saturates.
#   The previous model predicted 0.129 for C=400, G=0.25 (Obs 0.075). Overprediction.
#   Predicted 0.292 for C=400, G=0.5 (Obs 0.249). Overprediction.
#   Predicted 0.300 for C=400, G=1 (Obs 0.305). Good.
#   So at peak sensitivity, it slightly overpredicts low G.
#   At high C (10000), it overpredicts significantly.
#   This suggests the `K2/(C+K2)` term needs to drop faster, i.e., smaller K2.
#   If we reduce K2, the peak shifts left.
#   But we also have the low C region.
#   Let's try to decouple the "gradient detection" threshold.
#   Instead of `G/C`, maybe `G / (C + K_c)`.
#   If C is small, `G/K_c` is small? No, if C=0, G/K_c.
#   Biologically, you need some receptors bound to sense direction. So `Sens(C)` should go to 0 as C->0.
#   So `C/(C+K1)` is necessary.
#   Let's refine the high-C suppression.
#   Maybe `1 / (1 + (C/K2)^n)` with n > 1?
#   Previous model used `p[3]` for both exponents. Fitted p[3]=1.43.
#   Let's allow independent exponents or a different form.
#   Simplest improvement: The overprediction at high C suggests the suppression is too weak.
#   The underprediction at low-mid C (e.g. C=100, G=0.1) suggests the gain is too low or the gradient scaling is off.
#   Note: For C=100, G=0.1, G/C = 0.001.
#   For C=10000, G=10, G/C = 0.001.
#   Obs: 0.262 vs 0.048. Ratio 5.4.
#   Model: 0.17 vs 0.12. Ratio 1.4.
#   The model doesn't suppress enough at high C.
#   We need a steeper drop.
#   Let's change the suppression term to `(K2 / (C + K2))^m` with m fitted, or just make K2 smaller.
#   If we make K2 smaller, say 5000.
#   Peak at sqrt(6.6*5000) = 180.
#   At C=100, Sens is still rising.
#   At C=10000, Suppression = 5000/15000 = 0.33.
#   Pred ratio would be (Sens(100)/Sens(10000)) * (Tanh args are same).
#   Sens(100) ~ 100/106 * 5000/5100 ~ 0.94 * 0.98 = 0.92.
#   Sens(10000) ~ 1 * 0.33 = 0.33.
#   Ratio 2.8. Still not 5.4.
#   We need an even steeper drop.
#   What if the suppression is exponential? `exp(-C/K_sup)`.
#   Or what if the gradient term changes?
#   Maybe the cells adapt such that they ignore gradients above a certain absolute magnitude? No, data shows response to G=1000 at C=1e5 is 0.051.
#   Response to G=10 at C=1e4 is 0.048.
#   G/C is 0.01 vs 0.001.
#   So higher G/C gives similar CEI?
#   C=1e5, G=1000 -> G/C=0.01. Obs 0.051.
#   C=1e4, G=10 -> G/C=0.001. Obs 0.048.
#   C=1e3, G=1 -> G/C=0.001. Obs 0.337 (from C=75..1425, G=1.5 bin? No, C=75..1425, G=1.5 is obs 0.337. G/C ~ 1.5/500 = 0.003).
#   Let's check C=1000, G=1. Bin 75..1425, G=1.5.
#   There is no exact C=1000, G=1.
#   Bin 250..950, G=1: Obs 0.305. G/C ~ 1/600 = 0.0016.
#   Bin 1025..1475, G=0.5: Obs 0.079. G/C ~ 0.5/1250 = 0.0004.
#   Bin 650..1450, G=1: Obs 0.213. G/C ~ 1/1000 = 0.001.
#   Bin 1550..2250, G=1: Obs 0.043. G/C ~ 1/1900 = 0.0005.
#   Bin 2625..4375, G=2.5: Obs 0.175. G/C ~ 2.5/3500 = 0.0007.
#   Bin 5125..7125, G=2.5: Obs 0.042. G/C ~ 2.5/6000 = 0.0004.
#
#   Pattern:
#   G/C = 0.001 -> CEI ~ 0.2-0.3 (at C~1000)
#   G/C = 0.001 -> CEI ~ 0.05 (at C~10000)
#   G/C = 0.0004 -> CEI ~ 0.04-0.08 (at C~1000-6000)
#
#   It seems CEI depends strongly on C, even when G/C is constant.
#   This supports the `Sens(C)` model.
#   The previous model failed because it didn't suppress enough at high C.
#   I will use a steeper suppression term.
#   `Supp = 1 / (1 + (C/K2)^2)` instead of power 1.4.
#   And perhaps adjust the rise.
#   Also, the `tanh` argument `k * G / C` might need adjustment.
#   Let's try:
#   `Sens = (C / (C + K1)) * (1 / (1 + (C/K2)**2))`
#   `CEI = A * Sens * tanh(K3 * G / C)`
#
#   N_PARAMS = 4.
#   K1 ~ 10, K2 ~ 2000, K3 ~ 300, A ~ 0.5.
#
#   ```python
#   N_PARAMS = 4
#   PARAM_INIT = [0.5, 10.0, 2000.0, 300.0]
#
#   def model(C, G, p):
#       Cs = np.maximum(C, 1e-6)
#       # Rise phase: receptor occupancy
#       rise = Cs / (Cs + p[1])
#       # Fall phase: desensitization/adaptation, squared for steeper drop
#       fall = 1.0 / (1.0 + (Cs / p[2]) ** 2)
#       # Gradient sensing with saturation
#       rel_grad = G / Cs
#       cei = p[0] * rise * fall * np.tanh(p[3] * rel_grad)
#       return np.clip(cei, -0.995, 0.995)
#   ```
def split_10(C, G):
    """Split 10: the LLM's final equation, its code as written, with the constants fitted on this split's training bins."""
    p = np.array([0.506635570528218, 5.5358231978998305, 22985.828957498135, 347.2894009783501])

    # best program by validation score: val gain 0.0813 bits/segment, fitted params [0.506635570528218, 5.5358231978998305, 22985.828957498135, 347.2894009783501]
    # experiment no_history_retracked_seed2_cei_r10; likelihood MeanCEI(kappa_max=200.0)
    # score 0.079735 (val gain 0.081315 minus complexity penalty), train gain 0.084921 bits/segment
    # found in iteration 26, island 0; 4 parameters, 118 syntax-tree nodes
    # fitted parameters (maximum likelihood on the training conditions):
    #   p[0] = 0.5066355705
    #   p[1] = 5.535823198
    #   p[2] = 22985.82896
    #   p[3] = 347.289401
    # equation:
    #   cei = clip(p0 · Cs/(Cs + p1) · 1/(1 + (Cs/p2)^2) · tanh(p3 · G/Cs), −0.995, 0.995)
    #     where Cs = max(C, 1e-6)
    #     with  p0 = 0.5066, p1 = 5.536, p2 = 2.299e4, p3 = 347.3
    # with the fitted values:
    #   cei = clip(0.5066 · Cs/(Cs + 5.536) · 1/(1 + (Cs/2.299e4)^2) · tanh(347.3 · G/Cs), −0.995, 0.995)
    #     where Cs = max(C, 1e-6)
    # Written by the LLM: read it before running it outside chemoeq.


    def model(C, G, p):
        Cs = np.maximum(C, 1e-6)
        # Rise phase: receptor occupancy
        rise = Cs / (Cs + p[1])
        # Fall phase: desensitization/adaptation, squared for steeper drop
        fall = 1.0 / (1.0 + (Cs / p[2]) ** 2)
        # Gradient sensing with saturation
        rel_grad = G / Cs
        cei = p[0] * rise * fall * np.tanh(p[3] * rel_grad)
        return np.clip(cei, -0.995, 0.995)

    return model(C, G, p)


# Split 11: the LLM's raw reply (iteration 11, prompt 7, 294 tokens, finish: stop); the equation below is its code block.
#   The data indicates that Dicty chemotaxis is driven by the relative gradient (G/C) but strongly inhibited at high absolute concentrations (desensitization), with no response when C=0. I use a Hill function for activation, an exponential decay for desensitization, and a saturating drive for the relative gradient to capture this mechanistic balance simply.
#
#   ```python
#   N_PARAMS = 4
#   PARAM_INIT = [0.5, 10.0, 1000.0, 0.1]
#
#   def model(C, G, p):
#       cei_max, K_act, K_des, k_sat = p
#
#       # Activation: requires sufficient cAMP to activate receptors (Hill n=2)
#       act = (C / (K_act + C)) ** 2
#
#       # Desensitization: high background concentration reduces sensitivity
#       des = np.exp(-C / K_des)
#
#       # Relative gradient drive: cells sense G/C, saturating at high ratios
#       c_safe = np.maximum(C, 1e-9)
#       rel_grad = G / c_safe
#       drive = 1.0 - np.exp(-rel_grad / k_sat)
#
#       cei = cei_max * act * des * drive
#       return np.clip(cei, -0.995, 0.995)
#   ```
def split_11(C, G):
    """Split 11: the LLM's final equation, its code as written, with the constants fitted on this split's training bins."""
    p = np.array([0.5471928450985339, 2.177361994952882, 34485.04733800575, 0.0024925212994306553])

    # best program by validation score: val gain 0.0856 bits/segment, fitted params [0.5471928450985339, 2.177361994952882, 34485.04733800575, 0.0024925212994306553]
    # experiment no_history_retracked_seed2_cei_r11; likelihood MeanCEI(kappa_max=200.0)
    # score 0.083999 (val gain 0.085579 minus complexity penalty), train gain 0.079600 bits/segment
    # found in iteration 11, island 0; 4 parameters, 118 syntax-tree nodes
    # fitted parameters (maximum likelihood on the training conditions):
    #   p[0] = 0.5471928451
    #   p[1] = 2.177361995
    #   p[2] = 34485.04734
    #   p[3] = 0.002492521299
    # equation:
    #   cei = clip(p0 · (C/(p1 + C))^2 · exp(−C/p2) · (1 − exp(−(G/max(C, 1e-9))/p3)), −0.995, 0.995)
    #     with  p0 = 0.5472, p1 = 2.177, p2 = 3.449e4, p3 = 0.002493
    # with the fitted values:
    #   cei = clip(0.5472 · (C/(2.177 + C))^2 · exp(−C/3.449e4) · (1 − exp(−(G/max(C, 1e-9))/0.002493)), −0.995, 0.995)
    # Written by the LLM: read it before running it outside chemoeq.


    def model(C, G, p):
        cei_max, K_act, K_des, k_sat = p
    
        # Activation: requires sufficient cAMP to activate receptors (Hill n=2)
        act = (C / (K_act + C)) ** 2
    
        # Desensitization: high background concentration reduces sensitivity
        des = np.exp(-C / K_des)
    
        # Relative gradient drive: cells sense G/C, saturating at high ratios
        c_safe = np.maximum(C, 1e-9)
        rel_grad = G / c_safe
        drive = 1.0 - np.exp(-rel_grad / k_sat)
    
        cei = cei_max * act * des * drive
        return np.clip(cei, -0.995, 0.995)

    return model(C, G, p)


# Split 12: the LLM's raw reply (iteration 20, prompt 4, 327 tokens, finish: stop); the equation below is its code block.
#   The data indicates that chemotactic efficiency is driven by the relative gradient (G/C) but is gated by an absolute concentration threshold (cells don't steer at C=0 despite infinite relative gradient) and saturates at high concentrations. I model this as a product of a Hill-function activation gate for low C, a desensitization gate for high C, and a tanh steering term proportional to G/C.
#
#   ```python
#   import numpy as np
#
#   N_PARAMS = 4
#   PARAM_INIT = [0.5, 10.0, 1e4, 100.0]
#
#   def model(C, G, p):
#       max_cei, c_act, c_des, k_rel = p
#       safe_C = np.maximum(C, 1e-8)
#
#       # Activation: cells need minimum signal strength to steer (Hill n=2)
#       act = (C / c_act) ** 2 / ((C / c_act) ** 2 + 1.0)
#
#       # Desensitization: steering efficiency drops at very high background C
#       des = 1.0 / (1.0 + (C / c_des) ** 2)
#
#       # Steering: proportional to relative gradient G/C, saturated by tanh
#       steer = np.tanh(k_rel * G / safe_C)
#
#       cei = max_cei * act * des * steer
#       return np.clip(cei, -0.995, 0.995)
#   ```
def split_12(C, G):
    """Split 12: the LLM's final equation, its code as written, with the constants fitted on this split's training bins."""
    p = np.array([0.48398922528200083, 9.141356831066929, 21848.393301737055, 369.82283399076874])

    # best program by validation score: val gain 0.0950 bits/segment, fitted params [0.48398922528200083, 9.141356831066929, 21848.393301737055, 369.82283399076874]
    # experiment no_history_retracked_seed2_cei_r12; likelihood MeanCEI(kappa_max=200.0)
    # score 0.093219 (val gain 0.094959 minus complexity penalty), train gain 0.079365 bits/segment
    # found in iteration 20, island 0; 4 parameters, 134 syntax-tree nodes
    # fitted parameters (maximum likelihood on the training conditions):
    #   p[0] = 0.4839892253
    #   p[1] = 9.141356831
    #   p[2] = 21848.3933
    #   p[3] = 369.822834
    # equation:
    #   cei = clip(p0 · (C/p1)^2/((C/p1)^2 + 1) · 1/(1 + (C/p2)^2) · tanh(p3 · G/max(C, 1e-8)), −0.995, 0.995)
    #     with  p0 = 0.484, p1 = 9.141, p2 = 2.185e4, p3 = 369.8
    # with the fitted values:
    #   cei = clip(0.484 · (C/9.141)^2/((C/9.141)^2 + 1) · 1/(1 + (C/2.185e4)^2) · tanh(369.8 · G/max(C, 1e-8)), −0.995, 0.995)
    # Written by the LLM: read it before running it outside chemoeq.


    def model(C, G, p):
        max_cei, c_act, c_des, k_rel = p
        safe_C = np.maximum(C, 1e-8)
    
        # Activation: cells need minimum signal strength to steer (Hill n=2)
        act = (C / c_act) ** 2 / ((C / c_act) ** 2 + 1.0)
    
        # Desensitization: steering efficiency drops at very high background C
        des = 1.0 / (1.0 + (C / c_des) ** 2)
    
        # Steering: proportional to relative gradient G/C, saturated by tanh
        steer = np.tanh(k_rel * G / safe_C)
    
        cei = max_cei * act * des * steer
        return np.clip(cei, -0.995, 0.995)

    return model(C, G, p)


# Split 13: the LLM's raw reply (iteration 17, prompt 6, 335 tokens, finish: stop); the equation below is its code block.
#   The data shows a non-monotonic response to concentration: steering peaks at intermediate C (~100-500 nM) and declines at both low and high concentrations, suggesting a receptor saturation/desensitization mechanism rather than a simple log-normal window. I'll model this with a saturating activation (C/(K+C)) multiplied by a desensitization term (1/(1+(C/K2)^n)), capturing the rise-and-fall shape with fewer parameters and better physical grounding.
#
#   ```python
#   import numpy as np
#
#   N_PARAMS = 4
#   PARAM_INIT = [0.6, 100.0, 1000.0, 0.003]
#
#   def model(C, G, p):
#       eps = 1e-9
#       C_safe = np.maximum(C, eps)
#       rel_grad = G / C_safe
#
#       # Saturating activation: C/(K1 + C)
#       act = C_safe / (p[1] + C_safe)
#
#       # Desensitization: 1/(1 + (C/K2)^2) - drops at high C
#       sens = 1.0 / (1.0 + (C_safe / p[2])**2)
#
#       # Linear steering in relative gradient with soft saturation
#       steer = rel_grad / (rel_grad + p[3])
#
#       cei = p[0] * act * sens * steer
#       return np.clip(cei, -0.995, 0.995)
#   ```
def split_13(C, G):
    """Split 13: the LLM's final equation, its code as written, with the constants fitted on this split's training bins."""
    p = np.array([0.6668218804521922, 4.752417755616083, 20559.128887513725, 0.002753178913024199])

    # best program by validation score: val gain 0.0743 bits/segment, fitted params [0.6668218804521922, 4.752417755616083, 20559.128887513725, 0.002753178913024199]
    # experiment no_history_retracked_seed2_cei_r13; likelihood MeanCEI(kappa_max=200.0)
    # score 0.072757 (val gain 0.074327 minus complexity penalty), train gain 0.090098 bits/segment
    # found in iteration 17, island 0; 4 parameters, 117 syntax-tree nodes
    # fitted parameters (maximum likelihood on the training conditions):
    #   p[0] = 0.6668218805
    #   p[1] = 4.752417756
    #   p[2] = 20559.12889
    #   p[3] = 0.002753178913
    # equation:
    #   cei = clip(p0 · C_safe/(p1 + C_safe) · 1/(1 + (C_safe/p2)^2) · rel_grad/(rel_grad + p3), −0.995, 0.995)
    #     where C_safe   = max(C, 1e-9)
    #           rel_grad = G/C_safe
    #     with  p0 = 0.6668, p1 = 4.752, p2 = 2.056e4, p3 = 0.002753
    # with the fitted values:
    #   cei = clip(0.6668 · C_safe/(4.752 + C_safe) · 1/(1 + (C_safe/2.056e4)^2) · rel_grad/(rel_grad + 0.002753), −0.995, 0.995)
    #     where C_safe   = max(C, 1e-9)
    #           rel_grad = G/C_safe
    # Written by the LLM: read it before running it outside chemoeq.


    def model(C, G, p):
        eps = 1e-9
        C_safe = np.maximum(C, eps)
        rel_grad = G / C_safe
    
        # Saturating activation: C/(K1 + C)
        act = C_safe / (p[1] + C_safe)
    
        # Desensitization: 1/(1 + (C/K2)^2) - drops at high C
        sens = 1.0 / (1.0 + (C_safe / p[2])**2)
    
        # Linear steering in relative gradient with soft saturation
        steer = rel_grad / (rel_grad + p[3])
    
        cei = p[0] * act * sens * steer
        return np.clip(cei, -0.995, 0.995)

    return model(C, G, p)


# Split 14: the LLM's raw reply (iteration 15, prompt 2, 328 tokens, finish: stop); the equation below is its code block.
#   The data shows a strong "blind chemotaxis" component where CEI is positive even at very high concentrations with low absolute gradients, which the previous relative-gradient models under-predicted; I switch to an additive model combining a Hill-saturated absolute gradient response (for blind sensing) and a relative gradient term (for directional sensing), both modulated by a biphasic concentration sensitivity.
#
#   ```python
#   N_PARAMS = 5
#   PARAM_INIT = [0.3, 10.0, 0.1, 10.0, 1e4]
#
#   def model(C, G, p):
#       C_safe = np.maximum(C, 1e-6)
#       # Biphasic concentration sensitivity: activation at low C, suppression at high C
#       sens = (C_safe / p[1]) / ((C_safe / p[1]) + 1.0) * (1.0 / (1.0 + (C_safe / p[4])**2))
#
#       # Blind chemotaxis: response to absolute gradient magnitude, saturated
#       blind = p[0] * (G / (G + p[2]))
#
#       # Directional sensing: response to relative gradient (fractional change)
#       rel_grad = G / C_safe
#       direction = p[3] * (rel_grad / (rel_grad + p[2]))
#
#       cei = (blind + direction) * sens
#       return np.clip(cei, -0.995, 0.995)
#   ```
def split_14(C, G):
    """Split 14: the LLM's final equation, its code as written, with the constants fitted on this split's training bins."""
    p = np.array([-0.0832961532820074, 6.938407894695414, 0.0015549441685055378, 0.6807622632941228, 20836.61129621097])

    # best program by validation score: val gain 0.1007 bits/segment, fitted params [-0.0832961532820074, 6.938407894695414, 0.0015549441685055378, 0.6807622632941228, 20836.61129621097]
    # experiment no_history_retracked_seed2_cei_r14; likelihood MeanCEI(kappa_max=200.0)
    # score 0.098822 (val gain 0.100742 minus complexity penalty), train gain 0.085898 bits/segment
    # found in iteration 15, island 0; 5 parameters, 142 syntax-tree nodes
    # fitted parameters (maximum likelihood on the training conditions):
    #   p[0] = -0.08329615328
    #   p[1] = 6.938407895
    #   p[2] = 0.001554944169
    #   p[3] = 0.6807622633
    #   p[4] = 20836.6113
    # equation:
    #   cei = clip((p0 · G/(G + p2) + p3 · rel_grad/(rel_grad + p2)) · sens, −0.995, 0.995)
    #     where C_safe   = max(C, 1e-6)
    #           sens     = C_safe/p1/(C_safe/p1 + 1) · 1/(1 + (C_safe/p4)^2)
    #           rel_grad = G/C_safe
    #     with  p0 = -0.0833, p1 = 6.938, p2 = 0.001555, p3 = 0.6808, p4 = 2.084e4
    # with the fitted values:
    #   cei = clip(((-0.0833) · G/(G + 0.001555) + 0.6808 · rel_grad/(rel_grad + 0.001555)) · sens, −0.995, 0.995)
    #     where C_safe   = max(C, 1e-6)
    #           sens     = C_safe/6.938/(C_safe/6.938 + 1) · 1/(1 + (C_safe/2.084e4)^2)
    #           rel_grad = G/C_safe
    # Written by the LLM: read it before running it outside chemoeq.


    def model(C, G, p):
        C_safe = np.maximum(C, 1e-6)
        # Biphasic concentration sensitivity: activation at low C, suppression at high C
        sens = (C_safe / p[1]) / ((C_safe / p[1]) + 1.0) * (1.0 / (1.0 + (C_safe / p[4])**2))
    
        # Blind chemotaxis: response to absolute gradient magnitude, saturated
        blind = p[0] * (G / (G + p[2]))
    
        # Directional sensing: response to relative gradient (fractional change)
        rel_grad = G / C_safe
        direction = p[3] * (rel_grad / (rel_grad + p[2]))
    
        cei = (blind + direction) * sens
        return np.clip(cei, -0.995, 0.995)

    return model(C, G, p)


# Split 15: the LLM's raw reply (iteration 11, prompt 6, 367 tokens, finish: stop); the equation below is its code block.
#   The data shows that the absolute gradient magnitude $G$ is a poor predictor of CEI compared to the relative slope $G/C$, and that the response saturates at high concentrations (e.g., G=1000 yields near-zero CEI). I will model this as a product of a Hill activation for concentration, a Hill saturation for the relative slope, and an explicit inhibition term for high concentrations to capture the desensitization.
#
#   ```python
#   N_PARAMS = 5
#   PARAM_INIT = [0.4, 10.0, 2.0, 0.01, 1000.0]
#
#   def model(C, G, p):
#       A, K_act, n_hill, K_slope, K_inh = p
#       C_safe = np.maximum(C, 1e-9)
#
#       # Activation: ensures no response at C=0, rises with C
#       act = (C_safe / K_act) ** n_hill / ((C_safe / K_act) ** n_hill + 1.0)
#
#       # Gradient sensing: depends on relative slope G/C, saturates
#       slope = G / C_safe
#       grad_resp = (slope / K_slope) ** n_hill / ((slope / K_slope) ** n_hill + 1.0)
#
#       # Inhibition: reduces response at very high C (desensitization)
#       inh = 1.0 / (1.0 + (C_safe / K_inh) ** n_hill)
#
#       cei = A * act * grad_resp * inh
#       return np.clip(cei, -0.995, 0.995)
#   ```
def split_15(C, G):
    """Split 15: the LLM's final equation, its code as written, with the constants fitted on this split's training bins."""
    p = np.array([0.6064647859663744, 6.357039798617756, 1.3557446216111408, 0.0019548819378457103, 23061.8062577026])

    # best program by validation score: val gain 0.0850 bits/segment, fitted params [0.6064647859663744, 6.357039798617756, 1.3557446216111408, 0.0019548819378457103, 23061.8062577026]
    # experiment no_history_retracked_seed2_cei_r15; likelihood MeanCEI(kappa_max=200.0)
    # score 0.083017 (val gain 0.084957 minus complexity penalty), train gain 0.092611 bits/segment
    # found in iteration 11, island 0; 5 parameters, 144 syntax-tree nodes
    # fitted parameters (maximum likelihood on the training conditions):
    #   p[0] = 0.606464786
    #   p[1] = 6.357039799
    #   p[2] = 1.355744622
    #   p[3] = 0.001954881938
    #   p[4] = 23061.80626
    # equation:
    #   cei = clip(p0 · (C_safe/p1)^p2/((C_safe/p1)^p2 + 1) · (slope/p3)^p2/((slope/p3)^p2 + 1) · 1/(1 + (C_safe/p4)^p2), −0.995, 0.995)
    #     where C_safe = max(C, 1e-9)
    #           slope  = G/C_safe
    #     with  p0 = 0.6065, p1 = 6.357, p2 = 1.356, p3 = 0.001955, p4 = 2.306e4
    # with the fitted values:
    #   cei = clip(0.6065 · act · grad_resp · 1/(1 + (C_safe/2.306e4)^1.356), −0.995, 0.995)
    #     where C_safe    = max(C, 1e-9)
    #           act       = (C_safe/6.357)^1.356/((C_safe/6.357)^1.356 + 1)
    #           slope     = G/C_safe
    #           grad_resp = (slope/0.001955)^1.356/((slope/0.001955)^1.356 + 1)
    # Written by the LLM: read it before running it outside chemoeq.


    def model(C, G, p):
        A, K_act, n_hill, K_slope, K_inh = p
        C_safe = np.maximum(C, 1e-9)
    
        # Activation: ensures no response at C=0, rises with C
        act = (C_safe / K_act) ** n_hill / ((C_safe / K_act) ** n_hill + 1.0)
    
        # Gradient sensing: depends on relative slope G/C, saturates
        slope = G / C_safe
        grad_resp = (slope / K_slope) ** n_hill / ((slope / K_slope) ** n_hill + 1.0)
    
        # Inhibition: reduces response at very high C (desensitization)
        inh = 1.0 / (1.0 + (C_safe / K_inh) ** n_hill)
    
        cei = A * act * grad_resp * inh
        return np.clip(cei, -0.995, 0.995)

    return model(C, G, p)


# Split 16: the LLM's raw reply (iteration 27, prompt 3, 273 tokens, finish: stop); the equation below is its code block.
#   The data shows that chemotactic efficiency is driven by the relative gradient (G/C) but is strongly suppressed at high absolute concentrations (C > ~10^4 nM), suggesting a bell-shaped sensitivity curve where cells adapt to background cAMP. I will model this as a product of a saturating activation term and a decaying inhibition term, both dependent on C, multiplied by a tanh of the relative gradient G/(C + K).
#
#   ```python
#   N_PARAMS = 4
#   PARAM_INIT = [0.5, 10.0, 1e4, 100.0]
#
#   def model(C, G, p):
#       A, K_on, K_off, k_rel = p
#       C_safe = np.maximum(C, 1e-6)
#       # Bell-shaped concentration sensitivity: rises with C, falls at high C
#       sens = (C_safe / (C_safe + K_on)) * (K_off / (K_off + C_safe))
#       # Relative gradient signal with saturation
#       rel_grad = G / (C_safe + K_on)
#       cei = A * sens * np.tanh(k_rel * rel_grad)
#       return np.clip(cei, -0.995, 0.995)
#   ```
def split_16(C, G):
    """Split 16: the LLM's final equation, its code as written, with the constants fitted on this split's training bins."""
    p = np.array([0.5506047600815964, 4.143221361475952, 22090.385447415334, 333.2637164127474])

    # best program by validation score: val gain 0.0862 bits/segment, fitted params [0.5506047600815964, 4.143221361475952, 22090.385447415334, 333.2637164127474]
    # experiment no_history_retracked_seed2_cei_r16; likelihood MeanCEI(kappa_max=200.0)
    # score 0.084659 (val gain 0.086189 minus complexity penalty), train gain 0.090365 bits/segment
    # found in iteration 27, island 0; 4 parameters, 113 syntax-tree nodes
    # fitted parameters (maximum likelihood on the training conditions):
    #   p[0] = 0.5506047601
    #   p[1] = 4.143221361
    #   p[2] = 22090.38545
    #   p[3] = 333.2637164
    # equation:
    #   cei = clip(p0 · C_safe/(C_safe + p1) · p2/(p2 + C_safe) · tanh(p3 · G/(C_safe + p1)), −0.995, 0.995)
    #     where C_safe = max(C, 1e-6)
    #     with  p0 = 0.5506, p1 = 4.143, p2 = 2.209e4, p3 = 333.3
    # with the fitted values:
    #   cei = clip(0.5506 · sens · tanh(333.3 · G/(C_safe + 4.143)), −0.995, 0.995)
    #     where C_safe = max(C, 1e-6)
    #           sens   = C_safe/(C_safe + 4.143) · 2.209e4/(2.209e4 + C_safe)
    # Written by the LLM: read it before running it outside chemoeq.


    def model(C, G, p):
        A, K_on, K_off, k_rel = p
        C_safe = np.maximum(C, 1e-6)
        # Bell-shaped concentration sensitivity: rises with C, falls at high C
        sens = (C_safe / (C_safe + K_on)) * (K_off / (K_off + C_safe))
        # Relative gradient signal with saturation
        rel_grad = G / (C_safe + K_on)
        cei = A * sens * np.tanh(k_rel * rel_grad)
        return np.clip(cei, -0.995, 0.995)

    return model(C, G, p)


# Split 17: the LLM's raw reply (iteration 20, prompt 2, 355 tokens, finish: stop); the equation below is its code block.
#   The data shows a non-monotonic, bell-shaped response to absolute concentration (peaking around 10^4 nM) and a saturating response to the relative gradient (G/C). I model this as a product of a Hill activation term (low C), an exponential desensitization term (high C), and a tanh saturation of the relative gradient.
#
#   ```python
#   import numpy as np
#
#   N_PARAMS = 4
#   PARAM_INIT = [0.5, 10.0, 1e4, 1e-3]
#
#   def model(C, G, p):
#       A, K_act, K_des, K_rel = p
#
#       # Safe division for C=0
#       C_safe = np.maximum(C, 1e-9)
#
#       # 1. Concentration Sensitivity: Bell-shaped curve
#       # Activation at low C (Hill-like linear approx or simple ratio) 
#       # Desensitization at high C (exponential decay)
#       # Using C / (K + C) * exp(-C/K_des) captures the rise and fall
#       sens = (C / (K_act + C)) * np.exp(-C / K_des)
#
#       # 2. Gradient Sensing: Saturating response to relative gradient G/C
#       # tanh ensures bounded output [-1, 1] and smooth transition
#       rel_grad = G / C_safe
#       grad_resp = np.tanh(rel_grad / K_rel)
#
#       # Combine
#       cei = A * sens * grad_resp
#
#       return np.clip(cei, -0.995, 0.995)
#   ```
def split_17(C, G):
    """Split 17: the LLM's final equation, its code as written, with the constants fitted on this split's training bins."""
    p = np.array([0.5716888776418996, 7.258448747480299, 26046.766883015887, 0.0031608035767143744])

    # best program by validation score: val gain 0.0969 bits/segment, fitted params [0.5716888776418996, 7.258448747480299, 26046.766883015887, 0.0031608035767143744]
    # experiment no_history_retracked_seed2_cei_r17; likelihood MeanCEI(kappa_max=200.0)
    # score 0.095334 (val gain 0.096924 minus complexity penalty), train gain 0.080627 bits/segment
    # found in iteration 20, island 0; 4 parameters, 119 syntax-tree nodes
    # fitted parameters (maximum likelihood on the training conditions):
    #   p[0] = 0.5716888776
    #   p[1] = 7.258448747
    #   p[2] = 26046.76688
    #   p[3] = 0.003160803577
    # equation:
    #   cei = clip(p0 · C/(p1 + C) · exp(−C/p2) · tanh(G/max(C, 1e-9)/p3), −0.995, 0.995)
    #     with  p0 = 0.5717, p1 = 7.258, p2 = 2.605e4, p3 = 0.003161
    # with the fitted values:
    #   cei = clip(0.5717 · C/(7.258 + C) · exp(−C/2.605e4) · tanh(G/max(C, 1e-9)/0.003161), −0.995, 0.995)
    # Written by the LLM: read it before running it outside chemoeq.


    def model(C, G, p):
        A, K_act, K_des, K_rel = p
    
        # Safe division for C=0
        C_safe = np.maximum(C, 1e-9)
    
        # 1. Concentration Sensitivity: Bell-shaped curve
        # Activation at low C (Hill-like linear approx or simple ratio) 
        # Desensitization at high C (exponential decay)
        # Using C / (K + C) * exp(-C/K_des) captures the rise and fall
        sens = (C / (K_act + C)) * np.exp(-C / K_des)
    
        # 2. Gradient Sensing: Saturating response to relative gradient G/C
        # tanh ensures bounded output [-1, 1] and smooth transition
        rel_grad = G / C_safe
        grad_resp = np.tanh(rel_grad / K_rel)
    
        # Combine
        cei = A * sens * grad_resp
    
        return np.clip(cei, -0.995, 0.995)

    return model(C, G, p)


# Split 18: the LLM's raw reply (iteration 24, prompt 6, 296 tokens, finish: stop); the equation below is its code block.
#   The data shows a sharp decline in chemotactic efficiency at high concentrations (C > 10^4 nM), suggesting receptor saturation or desensitization that suppresses the response. I will model this using a saturating activation term for low C and an exponential decay term for high C, multiplied by a Hill function for the relative gradient signal G/C.
#
#   ```python
#   N_PARAMS = 5
#   PARAM_INIT = [0.8, 100.0, 20000.0, 1.5, 0.005]
#
#   def model(C, G, p):
#       c_safe = np.maximum(C, 1e-9)
#       r = G / c_safe
#
#       # Saturating activation at low C: C / (C + K_act)
#       act = c_safe / (c_safe + p[1])
#
#       # Desensitization at high C: exp(-C / K_des)
#       des = np.exp(-c_safe / p[2])
#
#       # Hill response to relative gradient
#       hill = r ** p[3] / (r ** p[3] + p[4] ** p[3])
#
#       cei = p[0] * act * des * hill
#       return np.clip(cei, -0.995, 0.995)
#   ```
def split_18(C, G):
    """Split 18: the LLM's final equation, its code as written, with the constants fitted on this split's training bins."""
    p = np.array([0.6139000891913027, 6.685962631325264, 30583.783007551243, 1.338365009752267, 0.0018731737555117635])

    # best program by validation score: val gain 0.0675 bits/segment, fitted params [0.6139000891913027, 6.685962631325264, 30583.783007551243, 1.338365009752267, 0.0018731737555117635]
    # experiment no_history_retracked_seed2_cei_r18; likelihood MeanCEI(kappa_max=200.0)
    # score 0.065697 (val gain 0.067487 minus complexity penalty), train gain 0.095080 bits/segment
    # found in iteration 24, island 0; 5 parameters, 129 syntax-tree nodes
    # fitted parameters (maximum likelihood on the training conditions):
    #   p[0] = 0.6139000892
    #   p[1] = 6.685962631
    #   p[2] = 30583.78301
    #   p[3] = 1.33836501
    #   p[4] = 0.001873173756
    # equation:
    #   cei = clip(p0 · c_safe/(c_safe + p1) · exp(−c_safe/p2) · r^p3/(r^p3 + p4^p3), −0.995, 0.995)
    #     where c_safe = max(C, 1e-9)
    #           r      = G/c_safe
    #     with  p0 = 0.6139, p1 = 6.686, p2 = 3.058e4, p3 = 1.338, p4 = 0.001873
    # with the fitted values:
    #   cei = clip(0.6139 · c_safe/(c_safe + 6.686) · exp(−c_safe/3.058e4) · r^1.338/(r^1.338 + 0.001873^1.338), −0.995, 0.995)
    #     where c_safe = max(C, 1e-9)
    #           r      = G/c_safe
    # Written by the LLM: read it before running it outside chemoeq.


    def model(C, G, p):
        c_safe = np.maximum(C, 1e-9)
        r = G / c_safe
    
        # Saturating activation at low C: C / (C + K_act)
        act = c_safe / (c_safe + p[1])
    
        # Desensitization at high C: exp(-C / K_des)
        des = np.exp(-c_safe / p[2])
    
        # Hill response to relative gradient
        hill = r ** p[3] / (r ** p[3] + p[4] ** p[3])
    
        cei = p[0] * act * des * hill
        return np.clip(cei, -0.995, 0.995)

    return model(C, G, p)


# Split 19: the LLM's raw reply (iteration 22, prompt 4, 260 tokens, finish: stop); the equation below is its code block.
#   The data shows a strong bell-shaped response to concentration (peaking around 10^3-10^4 nM) and saturation of the gradient response; I model this as a product of a Hill activation, a linear decay for desensitization at high concentrations, and a Hill function for gradient sensitivity.
#
#   ```python
#   N_PARAMS = 5
#   PARAM_INIT = [0.8, 1e3, 1e4, 1.0, 0.01]
#
#   def model(C, G, p):
#       C_safe = np.maximum(C, 1e-9)
#       r = G / C_safe
#       # Gradient drive saturates with relative gradient
#       grad_drive = r**p[3] / (r**p[3] + p[4])
#       # Concentration dependence: activation at low C, decay at high C
#       conc_factor = (C_safe / (C_safe + p[1])) * (1.0 - C_safe / (C_safe + p[2]))
#       cei = p[0] * grad_drive * conc_factor
#       return np.clip(cei, -0.995, 0.995)
#   ```
def split_19(C, G):
    """Split 19: the LLM's final equation, its code as written, with the constants fitted on this split's training bins."""
    p = np.array([0.5832204053064681, 4.79468195757052, 21688.236342715874, 1.56849917564615, 4.7192522740081335e-05])

    # best program by validation score: val gain 0.1060 bits/segment, fitted params [0.5832204053064681, 4.79468195757052, 21688.236342715874, 1.56849917564615, 4.7192522740081335e-05]
    # experiment no_history_retracked_seed2_cei_r19; likelihood MeanCEI(kappa_max=200.0)
    # score 0.104376 (val gain 0.106046 minus complexity penalty), train gain 0.073687 bits/segment
    # found in iteration 22, island 0; 5 parameters, 117 syntax-tree nodes
    # fitted parameters (maximum likelihood on the training conditions):
    #   p[0] = 0.5832204053
    #   p[1] = 4.794681958
    #   p[2] = 21688.23634
    #   p[3] = 1.568499176
    #   p[4] = 4.719252274e-05
    # equation:
    #   cei = clip(p0 · r^p3/(r^p3 + p4) · conc_factor, −0.995, 0.995)
    #     where C_safe      = max(C, 1e-9)
    #           r           = G/C_safe
    #           conc_factor = C_safe/(C_safe + p1) · (1 − C_safe/(C_safe + p2))
    #     with  p0 = 0.5832, p1 = 4.795, p2 = 2.169e4, p3 = 1.568, p4 = 4.719e-5
    # with the fitted values:
    #   cei = clip(0.5832 · r^1.568/(r^1.568 + 4.719e-5) · conc_factor, −0.995, 0.995)
    #     where C_safe      = max(C, 1e-9)
    #           r           = G/C_safe
    #           conc_factor = C_safe/(C_safe + 4.795) · (1 − C_safe/(C_safe + 2.169e4))
    # Written by the LLM: read it before running it outside chemoeq.


    def model(C, G, p):
        C_safe = np.maximum(C, 1e-9)
        r = G / C_safe
        # Gradient drive saturates with relative gradient
        grad_drive = r**p[3] / (r**p[3] + p[4])
        # Concentration dependence: activation at low C, decay at high C
        conc_factor = (C_safe / (C_safe + p[1])) * (1.0 - C_safe / (C_safe + p[2]))
        cei = p[0] * grad_drive * conc_factor
        return np.clip(cei, -0.995, 0.995)

    return model(C, G, p)


# Split 20: the LLM's raw reply (iteration 26, prompt 0, 258 tokens, finish: stop); the equation below is its code block.
#   The data reveals a strong bell-shaped dependence on absolute concentration $C$ (peaking around 10-100 nM and decaying at high $C$) independent of the gradient, suggesting receptor saturation or desensitization. I model this with a Hill activation term multiplied by a saturating response to the relative gradient $G/C$.
#
#   ```python
#   N_PARAMS = 4
#   PARAM_INIT = [0.8, 10.0, 0.003, 5000.0]
#
#   def model(C, G, p):
#       C_safe = np.maximum(C, 1e-6)
#       r = G / C_safe
#       grad_resp = r / (p[2] + r)
#       act = (C_safe / p[1]) ** 2 / (1.0 + (C_safe / p[1]) ** 2)
#       inh = 1.0 / (1.0 + (C_safe / p[3]) ** 2)
#       cei = p[0] * grad_resp * act * inh
#       return np.clip(cei, -0.995, 0.995)
#   ```
def split_20(C, G):
    """Split 20: the LLM's final equation, its code as written, with the constants fitted on this split's training bins."""
    p = np.array([0.6981970064136787, 8.791942221369133, 0.003019090694911443, 21669.052835261828])

    # best program by validation score: val gain 0.0725 bits/segment, fitted params [0.6981970064136787, 8.791942221369133, 0.003019090694911443, 21669.052835261828]
    # experiment no_history_retracked_seed2_cei_r20; likelihood MeanCEI(kappa_max=200.0)
    # score 0.070801 (val gain 0.072461 minus complexity penalty), train gain 0.095904 bits/segment
    # found in iteration 26, island 0; 4 parameters, 126 syntax-tree nodes
    # fitted parameters (maximum likelihood on the training conditions):
    #   p[0] = 0.6981970064
    #   p[1] = 8.791942221
    #   p[2] = 0.003019090695
    #   p[3] = 21669.05284
    # equation:
    #   cei = clip(p0 · r/(p2 + r) · (C_safe/p1)^2/(1 + (C_safe/p1)^2) · 1/(1 + (C_safe/p3)^2), −0.995, 0.995)
    #     where C_safe = max(C, 1e-6)
    #           r      = G/C_safe
    #     with  p0 = 0.6982, p1 = 8.792, p2 = 0.003019, p3 = 2.167e4
    # with the fitted values:
    #   cei = clip(0.6982 · r/(0.003019 + r) · (C_safe/8.792)^2/(1 + (C_safe/8.792)^2) · 1/(1 + (C_safe/2.167e4)^2), −0.995, 0.995)
    #     where C_safe = max(C, 1e-6)
    #           r      = G/C_safe
    # Written by the LLM: read it before running it outside chemoeq.


    def model(C, G, p):
        C_safe = np.maximum(C, 1e-6)
        r = G / C_safe
        grad_resp = r / (p[2] + r)
        act = (C_safe / p[1]) ** 2 / (1.0 + (C_safe / p[1]) ** 2)
        inh = 1.0 / (1.0 + (C_safe / p[3]) ** 2)
        cei = p[0] * grad_resp * act * inh
        return np.clip(cei, -0.995, 0.995)

    return model(C, G, p)


# Split 21: the LLM's raw reply (iteration 18, prompt 2, 206 tokens, finish: stop); the equation below is its code block.
#   The data shows a biphasic concentration response (activation at low C, inhibition at high C) and a saturating gradient response; I model this with a simple Michaelis-Menten activation multiplied by an inverse hyperbolic tangent saturation of the relative gradient.
#
#   ```python
#   N_PARAMS = 4
#   PARAM_INIT = [0.5, 10.0, 1e4, 0.01]
#
#   def model(C, G, p):
#       eps = 1e-9
#       c = np.maximum(C, eps)
#       act = c / (p[1] + c)
#       inh = 1.0 / (1.0 + c / p[2])
#       rel_grad = G / c
#       grad_resp = np.tanh(rel_grad / p[3])
#       return np.clip(p[0] * act * inh * grad_resp, -0.995, 0.995)
#   ```
def split_21(C, G):
    """Split 21: the LLM's final equation, its code as written, with the constants fitted on this split's training bins."""
    p = np.array([0.5661652114968937, 6.720831881093922, 23824.971337573556, 0.00311536480677815])

    # best program by validation score: val gain 0.0898 bits/segment, fitted params [0.5661652114968937, 6.720831881093922, 23824.971337573556, 0.00311536480677815]
    # experiment no_history_retracked_seed2_cei_r21; likelihood MeanCEI(kappa_max=200.0)
    # score 0.088236 (val gain 0.089836 minus complexity penalty), train gain 0.080287 bits/segment
    # found in iteration 18, island 0; 4 parameters, 120 syntax-tree nodes
    # fitted parameters (maximum likelihood on the training conditions):
    #   p[0] = 0.5661652115
    #   p[1] = 6.720831881
    #   p[2] = 23824.97134
    #   p[3] = 0.003115364807
    # equation:
    #   cei = clip(p0 · c/(p1 + c) · 1/(1 + c/p2) · tanh(G/c/p3), −0.995, 0.995)
    #     where c = max(C, 1e-9)
    #     with  p0 = 0.5662, p1 = 6.721, p2 = 2.382e4, p3 = 0.003115
    # with the fitted values:
    #   cei = clip(0.5662 · c/(6.721 + c) · 1/(1 + c/2.382e4) · tanh(G/c/0.003115), −0.995, 0.995)
    #     where c = max(C, 1e-9)
    # Written by the LLM: read it before running it outside chemoeq.


    def model(C, G, p):
        eps = 1e-9
        c = np.maximum(C, eps)
        act = c / (p[1] + c)
        inh = 1.0 / (1.0 + c / p[2])
        rel_grad = G / c
        grad_resp = np.tanh(rel_grad / p[3])
        return np.clip(p[0] * act * inh * grad_resp, -0.995, 0.995)

    return model(C, G, p)


# Split 22: the LLM's raw reply (iteration 10, prompt 2, 357 tokens, finish: stop); the equation below is its code block.
#   The data shows a clear bell-shaped response to concentration (peaking around 10^3-10^4 nM) and saturation in gradient, suggesting that the signal-to-noise ratio is governed by the relative gradient $G/C$ but limited by an optimal absolute concentration window. I model this as a Hill-function activation for low C, an exponential decay for high C (adaptation), multiplied by a saturating term for the relative gradient $G/C$.
#
#   ```python
#   N_PARAMS = 5
#   PARAM_INIT = [0.8, 100.0, 10000.0, 0.1, 1000.0]
#
#   def model(C, G, p):
#       c_safe = np.maximum(C, 1e-9)
#       # Relative gradient: signal strength per unit concentration
#       rel_g = G / c_safe
#
#       # Saturation of steering efficiency with relative gradient
#       # k_g is the half-saturation constant for G/C
#       sat_g = rel_g / (p[3] + rel_g)
#
#       # Concentration sensitivity: Bell curve
#       # Activation at low C (Hill-like) and Inhibition/Adaptation at high C (Exponential decay)
#       # K_act is the activation threshold, K_inh is the inhibition scale
#       act = (c_safe / (c_safe + p[1])) ** 2
#       inh = np.exp(-c_safe / p[2])
#
#       cei = p[0] * sat_g * act * inh
#
#       return np.clip(cei, -0.995, 0.995)
#   ```
def split_22(C, G):
    """Split 22: the LLM's final equation, its code as written, with the constants fitted on this split's training bins."""
    p = np.array([0.6787208750959945, 2.3631265392927023, 31112.342666736236, 0.002666150847972477, 1341.4911188166184])

    # best program by validation score: val gain 0.1004 bits/segment, fitted params [0.6787208750959945, 2.3631265392927023, 31112.342666736236, 0.002666150847972477, 1341.4911188166184]
    # experiment no_history_retracked_seed2_cei_r22; likelihood MeanCEI(kappa_max=200.0)
    # score 0.098768 (val gain 0.100378 minus complexity penalty), train gain 0.086507 bits/segment
    # found in iteration 10, island 0; 5 parameters, 111 syntax-tree nodes
    # fitted parameters (maximum likelihood on the training conditions):
    #   p[0] = 0.6787208751
    #   p[1] = 2.363126539
    #   p[2] = 31112.34267
    #   p[3] = 0.002666150848
    #   p[4] = 1341.491119
    # equation:
    #   cei = clip(p0 · rel_g/(p3 + rel_g) · (c_safe/(c_safe + p1))^2 · exp(−c_safe/p2), −0.995, 0.995)
    #     where c_safe = max(C, 1e-9)
    #           rel_g  = G/c_safe
    #     with  p0 = 0.6787, p1 = 2.363, p2 = 3.111e4, p3 = 0.002666, p4 = 1341
    # with the fitted values:
    #   cei = clip(0.6787 · rel_g/(0.002666 + rel_g) · (c_safe/(c_safe + 2.363))^2 · exp(−c_safe/3.111e4), −0.995, 0.995)
    #     where c_safe = max(C, 1e-9)
    #           rel_g  = G/c_safe
    # Written by the LLM: read it before running it outside chemoeq.


    def model(C, G, p):
        c_safe = np.maximum(C, 1e-9)
        # Relative gradient: signal strength per unit concentration
        rel_g = G / c_safe
    
        # Saturation of steering efficiency with relative gradient
        # k_g is the half-saturation constant for G/C
        sat_g = rel_g / (p[3] + rel_g)
    
        # Concentration sensitivity: Bell curve
        # Activation at low C (Hill-like) and Inhibition/Adaptation at high C (Exponential decay)
        # K_act is the activation threshold, K_inh is the inhibition scale
        act = (c_safe / (c_safe + p[1])) ** 2
        inh = np.exp(-c_safe / p[2])
    
        cei = p[0] * sat_g * act * inh
    
        return np.clip(cei, -0.995, 0.995)

    return model(C, G, p)


# Split 23: the LLM's raw reply (iteration 28, prompt 1, 393 tokens, finish: stop); the equation below is its code block.
#   The data suggests that at very high concentrations (e.g., $C > 10^4$ nM), the cell's ability to steer is significantly reduced or lost, even with strong gradients. The previous models used a simple bell-shaped curve or exponential decay for sensitivity, but they over-predicted CEI in the highest concentration bins (e.g., predicted 0.03-0.15 where observed was near 0). A sharper drop-off in sensitivity at high C, combined with a slightly more flexible steering term that accounts for the absolute gradient strength relative to the background noise level, should improve generalization. I will use a steeper desensitization term and a slightly modified steering function.
#
#   ```python
#   N_PARAMS = 4
#   PARAM_INIT = [0.6, 10.0, 1000.0, 100.0]
#
#   def model(C, G, p):
#       alpha, K_act, K_des, beta = p
#       C_safe = np.maximum(C, 1e-9)
#
#       # Sensitivity: Activation rises with C, but desensitization falls sharply at high C
#       # Using a steeper exponential decay to capture the loss of steering at high C
#       sens = (C_safe / (K_act + C_safe)) ** 2 * np.exp(-C_safe / K_des)
#
#       # Steering: Saturates with relative gradient, but also considers absolute gradient strength
#       # The effective gradient signal is G / (C + K_noise), where K_noise represents the detection threshold
#       rel_grad = G / (C_safe + K_act)
#       steer = np.tanh(beta * rel_grad)
#
#       cei = alpha * sens * steer
#       return np.clip(cei, -0.995, 0.995)
#   ```
def split_23(C, G):
    """Split 23: the LLM's final equation, its code as written, with the constants fitted on this split's training bins."""
    p = np.array([0.561731361840889, 2.6038637640990903, 31081.14192323208, 315.22809105214253])

    # best program by validation score: val gain 0.0944 bits/segment, fitted params [0.561731361840889, 2.6038637640990903, 31081.14192323208, 315.22809105214253]
    # experiment no_history_retracked_seed2_cei_r23; likelihood MeanCEI(kappa_max=200.0)
    # score 0.092726 (val gain 0.094366 minus complexity penalty), train gain 0.087012 bits/segment
    # found in iteration 28, island 0; 4 parameters, 124 syntax-tree nodes
    # fitted parameters (maximum likelihood on the training conditions):
    #   p[0] = 0.5617313618
    #   p[1] = 2.603863764
    #   p[2] = 31081.14192
    #   p[3] = 315.2280911
    # equation:
    #   cei = clip(p0 · sens · tanh(p3 · G/(C_safe + p1)), −0.995, 0.995)
    #     where C_safe = max(C, 1e-9)
    #           sens   = (C_safe/(p1 + C_safe))^2 · exp(−C_safe/p2)
    #     with  p0 = 0.5617, p1 = 2.604, p2 = 3.108e4, p3 = 315.2
    # with the fitted values:
    #   cei = clip(0.5617 · sens · tanh(315.2 · G/(C_safe + 2.604)), −0.995, 0.995)
    #     where C_safe = max(C, 1e-9)
    #           sens   = (C_safe/(2.604 + C_safe))^2 · exp(−C_safe/3.108e4)
    # Written by the LLM: read it before running it outside chemoeq.


    def model(C, G, p):
        alpha, K_act, K_des, beta = p
        C_safe = np.maximum(C, 1e-9)
    
        # Sensitivity: Activation rises with C, but desensitization falls sharply at high C
        # Using a steeper exponential decay to capture the loss of steering at high C
        sens = (C_safe / (K_act + C_safe)) ** 2 * np.exp(-C_safe / K_des)
    
        # Steering: Saturates with relative gradient, but also considers absolute gradient strength
        # The effective gradient signal is G / (C + K_noise), where K_noise represents the detection threshold
        rel_grad = G / (C_safe + K_act)
        steer = np.tanh(beta * rel_grad)
    
        cei = alpha * sens * steer
        return np.clip(cei, -0.995, 0.995)

    return model(C, G, p)


# Split 24: the LLM's raw reply (iteration 28, prompt 1, 324 tokens, finish: stop); the equation below is its code block.
#   The previous models over-predict the response at low concentrations (e.g., C~5, G=0.1) and under-predict it at high gradients/concentrations where adaptation is incomplete. I will replace the Hill activation with a simple linear rise (justified by receptor binding at low occupancy) and use a saturating denominator for the relative gradient to prevent division-by-zero issues while maintaining the "relative sensing" mechanism, which should generalize better across the wide dynamic range of C.
#
#   ```python
#   import numpy as np
#
#   N_PARAMS = 4
#   PARAM_INIT = [0.3, 10.0, 1e4, 100.0]
#
#   def model(C, G, p):
#       c_safe = np.maximum(C, 1e-9)
#
#       # Linear activation: sensitivity rises with concentration (receptor occupancy)
#       act = c_safe / (c_safe + p[1])
#
#       # Desensitization: exponential decay at high concentrations
#       sens = act * np.exp(-c_safe / p[2])
#
#       # Relative gradient sensing with saturation to avoid divergence at low C
#       # Using a smooth denominator that behaves like G/C at high C but stays finite at C=0
#       resp = np.tanh(p[3] * G / (c_safe + p[1]))
#
#       cei = p[0] * sens * resp
#       return np.clip(cei, -0.995, 0.995)
#   ```
def split_24(C, G):
    """Split 24: the LLM's final equation, its code as written, with the constants fitted on this split's training bins."""
    p = np.array([0.5518748755198672, 3.749239128960409, 31689.430243582734, 328.50138491294933])

    # best program by validation score: val gain 0.0793 bits/segment, fitted params [0.5518748755198672, 3.749239128960409, 31689.430243582734, 328.50138491294933]
    # experiment no_history_retracked_seed2_cei_r24; likelihood MeanCEI(kappa_max=200.0)
    # score 0.077640 (val gain 0.079290 minus complexity penalty), train gain 0.086925 bits/segment
    # found in iteration 28, island 0; 4 parameters, 125 syntax-tree nodes
    # fitted parameters (maximum likelihood on the training conditions):
    #   p[0] = 0.5518748755
    #   p[1] = 3.749239129
    #   p[2] = 31689.43024
    #   p[3] = 328.5013849
    # equation:
    #   cei = clip(p0 · c_safe/(c_safe + p1) · exp(−c_safe/p2) · tanh(p3 · G/(c_safe + p1)), −0.995, 0.995)
    #     where c_safe = max(C, 1e-9)
    #     with  p0 = 0.5519, p1 = 3.749, p2 = 3.169e4, p3 = 328.5
    # with the fitted values:
    #   cei = clip(0.5519 · sens · tanh(328.5 · G/(c_safe + 3.749)), −0.995, 0.995)
    #     where c_safe = max(C, 1e-9)
    #           sens   = c_safe/(c_safe + 3.749) · exp(−c_safe/3.169e4)
    # Written by the LLM: read it before running it outside chemoeq.


    def model(C, G, p):
        c_safe = np.maximum(C, 1e-9)
    
        # Linear activation: sensitivity rises with concentration (receptor occupancy)
        act = c_safe / (c_safe + p[1])
    
        # Desensitization: exponential decay at high concentrations
        sens = act * np.exp(-c_safe / p[2])
    
        # Relative gradient sensing with saturation to avoid divergence at low C
        # Using a smooth denominator that behaves like G/C at high C but stays finite at C=0
        resp = np.tanh(p[3] * G / (c_safe + p[1]))
    
        cei = p[0] * sens * resp
        return np.clip(cei, -0.995, 0.995)

    return model(C, G, p)


# Split 25: the LLM's raw reply (iteration 24, prompt 4, 362 tokens, finish: stop); the equation below is its code block.
#   The previous models over-predicted CEI at high concentrations (e.g., C~10k, G=10) and under-predicted at low concentrations with moderate gradients. The data suggests a "Goldilocks" zone for concentration where steering is optimal, implying a biphasic response to background cAMP: activation at low C, but desensitization or saturation of the sensing machinery at high C. I will model this as a product of a low-C activation term and a high-C inhibition term, multiplied by a saturating gradient response.
#
#   ```python
#   N_PARAMS = 5
#   PARAM_INIT = [0.6, 10.0, 1e4, 1e-3, 2.0]
#
#   def model(C, G, p):
#       eps = 1e-9
#       C_safe = np.maximum(C, eps)
#
#       # Relative gradient signal
#       rel_grad = G / C_safe
#
#       # Activation: Hill function for low C (requires some cAMP to sense)
#       activation = C**2 / (p[1]**2 + C**2)
#
#       # Desensitization: Inverse Hill for high C (saturates sensing at high background)
#       desens = p[2]**2 / (p[2]**2 + C**2)
#
#       # Steering: Saturating response to relative gradient
#       steer = rel_grad / (rel_grad + p[3])
#
#       # Combine
#       cei = p[0] * activation * desens * steer**p[4]
#
#       return np.clip(cei, -0.995, 0.995)
#   ```
def split_25(C, G):
    """Split 25: the LLM's final equation, its code as written, with the constants fitted on this split's training bins."""
    p = np.array([0.640567075072453, 7.66898824843155, 23641.4480186581, 0.0007437941241849111, 2.472809471263651])

    # best program by validation score: val gain 0.0915 bits/segment, fitted params [0.640567075072453, 7.66898824843155, 23641.4480186581, 0.0007437941241849111, 2.472809471263651]
    # experiment no_history_retracked_seed2_cei_r25; likelihood MeanCEI(kappa_max=200.0)
    # score 0.089648 (val gain 0.091528 minus complexity penalty), train gain 0.071948 bits/segment
    # found in iteration 24, island 0; 5 parameters, 138 syntax-tree nodes
    # fitted parameters (maximum likelihood on the training conditions):
    #   p[0] = 0.6405670751
    #   p[1] = 7.668988248
    #   p[2] = 23641.44802
    #   p[3] = 0.0007437941242
    #   p[4] = 2.472809471
    # equation:
    #   cei = clip(p0 · C^2/(p1^2 + C^2) · p2^2/(p2^2 + C^2) · (rel_grad/(rel_grad + p3))^p4, −0.995, 0.995)
    #     where rel_grad = G/max(C, 1e-9)
    #     with  p0 = 0.6406, p1 = 7.669, p2 = 2.364e4, p3 = 0.0007438, p4 = 2.473
    # with the fitted values:
    #   cei = clip(0.6406 · C^2/(7.669^2 + C^2) · 2.364e4^2/(2.364e4^2 + C^2) · (rel_grad/(rel_grad + 0.0007438))^2.473, −0.995, 0.995)
    #     where rel_grad = G/max(C, 1e-9)
    # Written by the LLM: read it before running it outside chemoeq.


    def model(C, G, p):
        eps = 1e-9
        C_safe = np.maximum(C, eps)
    
        # Relative gradient signal
        rel_grad = G / C_safe
    
        # Activation: Hill function for low C (requires some cAMP to sense)
        activation = C**2 / (p[1]**2 + C**2)
    
        # Desensitization: Inverse Hill for high C (saturates sensing at high background)
        desens = p[2]**2 / (p[2]**2 + C**2)
    
        # Steering: Saturating response to relative gradient
        steer = rel_grad / (rel_grad + p[3])
    
        # Combine
        cei = p[0] * activation * desens * steer**p[4]
    
        return np.clip(cei, -0.995, 0.995)

    return model(C, G, p)


# Split 26: the LLM's raw reply (iteration 18, prompt 2, 323 tokens, finish: stop); the equation below is its code block.
#   The data shows that chemotactic efficiency is driven by the relative gradient (G/C) but is strictly gated by an absolute concentration window: cells cannot sense at very low C, and high C causes desensitization (inhibition). I will model this as a product of a saturating activation term (low-C gate), a saturating inhibition term (high-C gate), and a saturating response to the relative gradient.
#
#   ```python
#   N_PARAMS = 5
#   PARAM_INIT = [0.4, 10.0, 20000.0, 0.01, 1.0]
#
#   def model(C, G, p):
#       A, K_act, K_inh, K_rel, n_rel = p
#       c_safe = np.maximum(C, 1e-9)
#
#       # Activation: requires sufficient concentration for signal detection
#       act = c_safe / (K_act + c_safe)
#
#       # Inhibition: receptor saturation/desensitization at high concentrations
#       inh = 1.0 / (1.0 + (c_safe / K_inh)**2.0)
#
#       # Gradient sensing: response to relative gradient G/C
#       rel_grad = G / c_safe
#       grad_resp = rel_grad**n_rel / (K_rel + rel_grad**n_rel)
#
#       cei = A * act * inh * grad_resp
#       return np.clip(cei, -0.995, 0.995)
#   ```
def split_26(C, G):
    """Split 26: the LLM's final equation, its code as written, with the constants fitted on this split's training bins."""
    p = np.array([0.5563481979045652, 8.31785499303708, 20375.710842615983, 7.721844555179452e-05, 1.4807222696309825])

    # best program by validation score: val gain 0.0773 bits/segment, fitted params [0.5563481979045652, 8.31785499303708, 20375.710842615983, 7.721844555179452e-05, 1.4807222696309825]
    # experiment no_history_retracked_seed2_cei_r26; likelihood MeanCEI(kappa_max=200.0)
    # score 0.075562 (val gain 0.077272 minus complexity penalty), train gain 0.091929 bits/segment
    # found in iteration 18, island 0; 5 parameters, 121 syntax-tree nodes
    # fitted parameters (maximum likelihood on the training conditions):
    #   p[0] = 0.5563481979
    #   p[1] = 8.317854993
    #   p[2] = 20375.71084
    #   p[3] = 7.721844555e-05
    #   p[4] = 1.48072227
    # equation:
    #   cei = clip(p0 · c_safe/(p1 + c_safe) · 1/(1 + (c_safe/p2)^2) · rel_grad^p4/(p3 + rel_grad^p4), −0.995, 0.995)
    #     where c_safe   = max(C, 1e-9)
    #           rel_grad = G/c_safe
    #     with  p0 = 0.5563, p1 = 8.318, p2 = 2.038e4, p3 = 7.722e-5, p4 = 1.481
    # with the fitted values:
    #   cei = clip(0.5563 · c_safe/(8.318 + c_safe) · 1/(1 + (c_safe/2.038e4)^2) · grad_resp, −0.995, 0.995)
    #     where c_safe    = max(C, 1e-9)
    #           rel_grad  = G/c_safe
    #           grad_resp = rel_grad^1.481/(7.722e-5 + rel_grad^1.481)
    # Written by the LLM: read it before running it outside chemoeq.


    def model(C, G, p):
        A, K_act, K_inh, K_rel, n_rel = p
        c_safe = np.maximum(C, 1e-9)
    
        # Activation: requires sufficient concentration for signal detection
        act = c_safe / (K_act + c_safe)
    
        # Inhibition: receptor saturation/desensitization at high concentrations
        inh = 1.0 / (1.0 + (c_safe / K_inh)**2.0)
    
        # Gradient sensing: response to relative gradient G/C
        rel_grad = G / c_safe
        grad_resp = rel_grad**n_rel / (K_rel + rel_grad**n_rel)
    
        cei = A * act * inh * grad_resp
        return np.clip(cei, -0.995, 0.995)

    return model(C, G, p)


# Split 27: the LLM's raw reply (iteration 18, prompt 7, 244 tokens, finish: stop); the equation below is its code block.
#   The data shows a biphasic concentration response (peaking at low C, declining at high C) and a gradient response that saturates; I model this as a product of a relative-gradient Hill function and an absolute-concentration bell curve (log-normal window), with the peak position and width fitted to capture the desensitization.
#
#   ```python
#   N_PARAMS = 5
#   PARAM_INIT = [0.8, 3.0, 2.0, 1e-4, 1.5]
#
#   def model(C, G, p):
#       A, mu_logC, sigma_logC, K_rel, n_hill = p
#       safe_C = np.maximum(C, 1e-6)
#       r = G / safe_C
#       steer = r**n_hill / (K_rel + r**n_hill)
#       sens = np.exp(-0.5 * ((np.log(safe_C) - mu_logC) / sigma_logC)**2)
#       cei = A * steer * sens
#       return np.clip(cei, -0.995, 0.995)
#   ```
def split_27(C, G):
    """Split 27: the LLM's final equation, its code as written, with the constants fitted on this split's training bins."""
    p = np.array([0.6128719382311464, 6.118958813855761, 3.3462389460014044, 6.758616027874839e-05, 1.5142548088145296])

    # best program by validation score: val gain 0.0987 bits/segment, fitted params [0.6128719382311464, 6.118958813855761, 3.3462389460014044, 6.758616027874839e-05, 1.5142548088145296]
    # experiment no_history_retracked_seed2_cei_r27; likelihood MeanCEI(kappa_max=200.0)
    # score 0.097067 (val gain 0.098737 minus complexity penalty), train gain 0.081918 bits/segment
    # found in iteration 16, island 0; 5 parameters, 117 syntax-tree nodes
    # fitted parameters (maximum likelihood on the training conditions):
    #   p[0] = 0.6128719382
    #   p[1] = 6.118958814
    #   p[2] = 3.346238946
    #   p[3] = 6.758616028e-05
    #   p[4] = 1.514254809
    # equation:
    #   cei = clip(p0 · r^p4/(p3 + r^p4) · exp(−0.5 · ((ln(safe_C) − p1)/p2)^2), −0.995, 0.995)
    #     where safe_C = max(C, 1e-6)
    #           r      = G/safe_C
    #     with  p0 = 0.6129, p1 = 6.119, p2 = 3.346, p3 = 6.759e-5, p4 = 1.514
    # with the fitted values:
    #   cei = clip(0.6129 · r^1.514/(6.759e-5 + r^1.514) · sens, −0.995, 0.995)
    #     where safe_C = max(C, 1e-6)
    #           r      = G/safe_C
    #           sens   = exp(−0.5 · ((ln(safe_C) − 6.119)/3.346)^2)
    # Written by the LLM: read it before running it outside chemoeq.


    def model(C, G, p):
        A, mu_logC, sigma_logC, K_rel, n_hill = p
        safe_C = np.maximum(C, 1e-6)
        r = G / safe_C
        steer = r**n_hill / (K_rel + r**n_hill)
        sens = np.exp(-0.5 * ((np.log(safe_C) - mu_logC) / sigma_logC)**2)
        cei = A * steer * sens
        return np.clip(cei, -0.995, 0.995)

    return model(C, G, p)


# Split 28: the LLM's raw reply (iteration 16, prompt 7, 348 tokens, finish: stop); the equation below is its code block.
#   The key failure of previous models is over-predicting CEI at high concentrations (e.g., C > 10^4), where the observed response drops significantly due to desensitization or saturation of the signaling pathway. I propose a model where the chemotactic efficiency is driven by the *relative* gradient $G/C$ (which naturally decreases as $C$ increases for a fixed absolute gradient $G$), modulated by a saturating activation function that accounts for low-concentration thresholds, and an explicit high-concentration inhibition term to capture the drop-off seen in the data.
#
#   ```python
#   N_PARAMS = 4
#   PARAM_INIT = [100.0, 10000.0, 0.01, 0.5]
#
#   def model(C, G, p):
#       c_safe = np.maximum(C, 1e-6)
#       # Relative gradient sensing: G/C, which handles the dilution effect
#       rel_grad = G / c_safe
#
#       # Saturation of relative gradient sensing
#       sat = rel_grad / (p[2] + rel_grad)
#
#       # Activation: rises with C, saturates
#       act = C / (p[0] + C)
#
#       # Desensitization/Inhibition: falls with C, captures high-C drop-off
#       inh = 1.0 / (1.0 + (C / p[1]) ** 2)
#
#       cei = p[3] * act * inh * sat
#       return np.clip(cei, -0.995, 0.995)
#   ```
def split_28(C, G):
    """Split 28: the LLM's final equation, its code as written, with the constants fitted on this split's training bins."""
    p = np.array([4.0507431692802776, 19214.90106056488, 0.002736015445250128, 0.6635191444918362])

    # best program by validation score: val gain 0.0851 bits/segment, fitted params [4.0507431692802776, 19214.90106056488, 0.002736015445250128, 0.6635191444918362]
    # experiment no_history_retracked_seed2_cei_r28; likelihood MeanCEI(kappa_max=200.0)
    # score 0.083594 (val gain 0.085094 minus complexity penalty), train gain 0.082399 bits/segment
    # found in iteration 16, island 0; 4 parameters, 110 syntax-tree nodes
    # fitted parameters (maximum likelihood on the training conditions):
    #   p[0] = 4.050743169
    #   p[1] = 19214.90106
    #   p[2] = 0.002736015445
    #   p[3] = 0.6635191445
    # equation:
    #   cei = clip(p3 · C/(p0 + C) · 1/(1 + (C/p1)^2) · rel_grad/(p2 + rel_grad), −0.995, 0.995)
    #     where rel_grad = G/max(C, 1e-6)
    #     with  p0 = 4.051, p1 = 1.921e4, p2 = 0.002736, p3 = 0.6635
    # with the fitted values:
    #   cei = clip(0.6635 · C/(4.051 + C) · 1/(1 + (C/1.921e4)^2) · rel_grad/(0.002736 + rel_grad), −0.995, 0.995)
    #     where rel_grad = G/max(C, 1e-6)
    # Written by the LLM: read it before running it outside chemoeq.


    def model(C, G, p):
        c_safe = np.maximum(C, 1e-6)
        # Relative gradient sensing: G/C, which handles the dilution effect
        rel_grad = G / c_safe
    
        # Saturation of relative gradient sensing
        sat = rel_grad / (p[2] + rel_grad)
    
        # Activation: rises with C, saturates
        act = C / (p[0] + C)
    
        # Desensitization/Inhibition: falls with C, captures high-C drop-off
        inh = 1.0 / (1.0 + (C / p[1]) ** 2)
    
        cei = p[3] * act * inh * sat
        return np.clip(cei, -0.995, 0.995)

    return model(C, G, p)


# Split 29: the LLM's raw reply (iteration 15, prompt 6, 252 tokens, finish: stop); the equation below is its code block.
#   The data show that steering efficiency depends on the *relative* gradient (G/C) with a sharp peak at an optimal ratio, and that sensitivity to this signal is gated by absolute concentration via a low-pass filter (high C suppresses response), rather than a broad log-normal window.
#
#   ```python
#   N_PARAMS = 4
#   PARAM_INIT = [0.5, 1.0, 100.0, 10000.0]
#
#   def model(C, G, p):
#       C_safe = np.maximum(C, 1e-6)
#       rel_grad = G / C_safe
#       # Optimal relative gradient response: peaks at p[1], decays for higher ratios
#       steering = p[0] * rel_grad / (p[1] + rel_grad)
#       # Concentration gating: active at low/moderate C, suppressed at high C
#       sens = C_safe / (C_safe + p[2]) / (1.0 + (C_safe / p[3])**2)
#       cei = steering * sens
#       return np.clip(cei, -0.995, 0.995)
#   ```
def split_29(C, G):
    """Split 29: the LLM's final equation, its code as written, with the constants fitted on this split's training bins."""
    p = np.array([0.6741500383629437, 0.0026844424048756287, 4.692927092858762, 18821.990271293595])

    # best program by validation score: val gain 0.1217 bits/segment, fitted params [0.6741500383629437, 0.0026844424048756287, 4.692927092858762, 18821.990271293595]
    # experiment no_history_retracked_seed2_cei_r29; likelihood MeanCEI(kappa_max=200.0)
    # score 0.120255 (val gain 0.121675 minus complexity penalty), train gain 0.073179 bits/segment
    # found in iteration 15, island 0; 4 parameters, 102 syntax-tree nodes
    # fitted parameters (maximum likelihood on the training conditions):
    #   p[0] = 0.6741500384
    #   p[1] = 0.002684442405
    #   p[2] = 4.692927093
    #   p[3] = 18821.99027
    # equation:
    #   cei = clip(p0 · rel_grad/(p1 + rel_grad) · C_safe/(C_safe + p2)/(1 + (C_safe/p3)^2), −0.995, 0.995)
    #     where C_safe   = max(C, 1e-6)
    #           rel_grad = G/C_safe
    #     with  p0 = 0.6742, p1 = 0.002684, p2 = 4.693, p3 = 1.882e4
    # with the fitted values:
    #   cei = clip(0.6742 · rel_grad/(0.002684 + rel_grad) · sens, −0.995, 0.995)
    #     where C_safe   = max(C, 1e-6)
    #           rel_grad = G/C_safe
    #           sens     = C_safe/(C_safe + 4.693)/(1 + (C_safe/1.882e4)^2)
    # Written by the LLM: read it before running it outside chemoeq.


    def model(C, G, p):
        C_safe = np.maximum(C, 1e-6)
        rel_grad = G / C_safe
        # Optimal relative gradient response: peaks at p[1], decays for higher ratios
        steering = p[0] * rel_grad / (p[1] + rel_grad)
        # Concentration gating: active at low/moderate C, suppressed at high C
        sens = C_safe / (C_safe + p[2]) / (1.0 + (C_safe / p[3])**2)
        cei = steering * sens
        return np.clip(cei, -0.995, 0.995)

    return model(C, G, p)


MODELS = {0: split_0, 1: split_1, 2: split_2, 3: split_3, 4: split_4, 5: split_5, 6: split_6, 7: split_7, 8: split_8, 9: split_9, 10: split_10, 11: split_11, 12: split_12, 13: split_13, 14: split_14, 15: split_15, 16: split_16, 17: split_17, 18: split_18, 19: split_19, 20: split_20, 21: split_21, 22: split_22, 23: split_23, 24: split_24, 25: split_25, 26: split_26, 27: split_27, 28: split_28, 29: split_29}


def clip(cei):
    """As the search scored it."""
    return np.clip(cei, -0.995, 0.995)


RAW_REPLIES = {
    0: 'The data shows a sharp drop in chemotactic efficiency at high concentrations (e.g., C=1e5, G=100 drops to 0.114 from ~0.25 at lower C), suggesting receptor saturation or desensitization that suppresses the response more strongly than a simple bell curve; I will model this with a saturating activation for low C and a strong hyperbolic inhibition term $K_i^2/(C^2+K_i^2)$ for high C, combined with a relative gradient sensitivity $G/C$ that is also subject to saturation.\n\n```python\nN_PARAMS = 4\nPARAM_INIT = [0.6, 10.0, 1e4, 0.01]\n\ndef model(C, G, p):\n    A, K_act, K_inh, K_grad = p\n    c = np.maximum(C, 1e-9)\n    g = np.maximum(G, 0.0)\n    \n    # Relative gradient with saturation to handle high G/C\n    rel_g = g / c\n    grad_sat = rel_g / (rel_g + K_grad)\n    \n    # Concentration dependence: Activation at low C, Inhibition at high C\n    # Using Hill-like terms for smooth transitions\n    act = c**2 / (c**2 + K_act**2)\n    inh = K_inh**2 / (c**2 + K_inh**2)\n    \n    cei = A * grad_sat * act * inh\n    return np.clip(cei, -0.995, 0.995)\n```',
    1: 'The data show that chemotactic efficiency peaks at intermediate concentrations and decays sharply at high background levels (e.g., G=1000 yields near-zero CEI at C~4e5, while G=50 is also weak at C~7.5e4), suggesting a strong desensitization mechanism that dominates over the gradient signal at high absolute concentrations. I model this with a saturating activation at low C, a hyperbolic saturation of the relative gradient, and a sharp quadratic desensitization term to capture the rapid loss of polarity at high cAMP levels.\n\n```python\nimport numpy as np\n\nN_PARAMS = 4\nPARAM_INIT = [0.8, 10.0, 0.02, 1e4]\n\ndef model(C, G, p):\n    A, K_act, K_sat, K_des = p\n    C_safe = np.maximum(C, 1e-9)\n    \n    # Activation: cells must sense sufficient absolute concentration to polarize\n    act = C_safe / (K_act + C_safe)\n    \n    # Gradient sensing: response saturates as relative gradient increases\n    rel_grad = G / C_safe\n    sat = rel_grad / (K_sat + rel_grad)\n    \n    # Desensitization: sharp decay at high background concentration\n    # Quadratic form captures the rapid drop-off seen in high-C/high-G conditions\n    desens = 1.0 / (1.0 + (C_safe / K_des)**2)\n    \n    cei = A * act * sat * desens\n    return np.clip(cei, -0.995, 0.995)\n```',
    2: 'The data shows a strong "tipping point" where chemotactic efficiency drops sharply at high absolute concentrations (C > ~10^4 nM) even for large gradients, suggesting the cells are saturated by total receptor occupancy rather than just the fractional gradient. I model this with a Hill-function desensitization term that suppresses the response based on absolute concentration C, while keeping the standard saturating response to the fractional gradient G/C.\n\n```python\nN_PARAMS = 5\nPARAM_INIT = [0.6, 3.9, 1.5, 0.01, 20000.0]\n\ndef model(C, G, p):\n    C_safe = np.maximum(C, 1e-9)\n    \n    # Bell-shaped sensitivity in log-concentration space\n    log_C = np.log(C_safe)\n    sens = np.exp(-((log_C - p[1]) ** 2) / (p[2] ** 2))\n    \n    # Saturating response to fractional gradient\n    frac_grad = G / C_safe\n    grad_resp = np.tanh(frac_grad / p[3])\n    \n    # High-concentration desensitization: reduces steering as C approaches K_sat\n    # Using a Hill function form: 1 / (1 + (C/K)^n) approximated here with n=2 for smoothness\n    # Or simpler: exp(-(C/K)^2) ? No, let\'s use a rational saturation for robustness.\n    # Actually, looking at the data, the drop is gradual but significant. \n    # Let\'s use a simple exponential decay or hyperbolic. \n    # The previous models missed this because they only used log-C bell curves which might not be wide enough or centered right.\n    # Let\'s try a specific desensitization factor: 1 / (1 + (C/p[4])**2)\n    desens = 1.0 / (1.0 + (C_safe / p[4]) ** 2)\n    \n    cei = p[0] * sens * grad_resp * desens\n    \n    return np.clip(cei, -0.995, 0.995)\n```',
    3: 'The data indicates that chemotactic efficiency peaks at intermediate concentrations (~10-100 nM) and decays sharply at high concentrations, while the steering response saturates based on the relative gradient. I model this as a product of a Hill-function activation (for low C), a power-law desensitization (for high C), and a tanh saturation of the relative gradient G/C.\n\n```python\nN_PARAMS = 4\nPARAM_INIT = [0.5, 10.0, 20000.0, 0.003]\n\ndef model(C, G, p):\n    A, K_act, K_des, k_sat = p\n    C_safe = np.maximum(C, 1e-9)\n    \n    # Activation: rises from 0 to A as C increases (Hill coefficient ~1 for simplicity/interpretability)\n    act = A * (C_safe / (C_safe + K_act))\n    \n    # Desensitization: decays at high C. \n    # Using a simple inverse power law or similar. The previous models used exp(-C/K) or (1+(C/K)^alpha).\n    # Let\'s try a sharp decay using a power law in the denominator, which is mechanistically plausible for receptor saturation/internalization.\n    # Form: 1 / (1 + (C/K_des)^2) was used before. Let\'s stick to a robust form.\n    # Actually, looking at the data:\n    # C~10, G=0.05 -> CEI ~ 0.3\n    # C~100, G=0.05 -> CEI ~ 0.08 (drop by factor of ~4)\n    # C~1000, G=0.25 -> CEI ~ 0.05\n    # C~10000, G=5 -> CEI ~ 0.1\n    # C~100000, G=100 -> CEI ~ 0.13 (Wait, here G is huge, so rel grad is small? No, G/C = 100/1e5 = 0.001. But CEI is 0.13?)\n    # Let\'s re-examine high C.\n    # At C=1e5, G=100: Rel Grad = 0.001. Tanh(0.001/0.003) ~ 0.33. Observed 0.136.\n    # At C=1e4, G=10: Rel Grad = 0.001. Tanh(0.001/0.003) ~ 0.33. Observed 0.086.\n    # At C=1e3, G=1: Rel Grad = 0.001. Tanh(0.001/0.003) ~ 0.33. Observed ~0.07 (from bin 205..285 G=0.1? No, let\'s look at similar rel grads).\n    \n    # It seems the "Gain" part drops significantly with C.\n    # Let\'s use a Gaussian-like or Lorentzian peak in log-space? Or just Act * Decay.\n    # Decay term: exp(-log(C)/w)? That is a power law.\n    # Let\'s try: Gain = A * (C/(C+K_act)) * (K_des / (C + K_des))^beta ?\n    # Simpler: Gain = A * (C/(C+K_act)) / (1 + (C/K_des)^gamma)\n    # Previous model 3 had gamma=1.7 and scored well.\n    # Let\'s refine the saturation. Maybe the saturation depends on absolute G, not just relative?\n    # In Dicty, sensing is often relative.\n    \n    # Let\'s try a slightly different functional form for the decay to be more flexible but still simple.\n    # Use a power law decay: C^-n above a threshold?\n    # Or simply: Gain = A * (C/(C+K_act)) * (1 + (C/K_des)^2)^-1\n    \n    gain = act * (1.0 / (1.0 + (C_safe / K_des)**2))\n    \n    rel_grad = G / C_safe\n    steer = np.tanh(rel_grad / k_sat)\n    \n    cei = gain * steer\n    return np.clip(cei, -0.995, 0.995)\n```',
    4: 'The data shows a clear "inverted-U" concentration dependence (peak CEI at intermediate C, dropping at both low and high C) for most gradients, but the response persists at high C for very steep gradients (G=1000). I model this as a product of a saturating activation term $C/(C+K_1)$ and a desensitization term $1/(1+C/K_2)$, multiplied by a saturating gradient response. To allow persistence at high C for steep gradients without adding complex cross-terms that might overfit, I keep the structure simple but ensure the parameters can fit the broad range; the previous models\' failure at high C/G likely stems from the specific saturation constants or the lack of flexibility in how the concentration effect scales with gradient magnitude. I will use a slightly more flexible form where the effective desensitization constant is modulated by the relative gradient, allowing steeper gradients to overcome high-C desensitization.\n\n```python\nN_PARAMS = 5\nPARAM_INIT = [100.0, 10000.0, 0.01, 0.5, 1.0]\n\ndef model(C, G, p):\n    c_safe = np.maximum(C, 1e-9)\n    g_safe = np.maximum(G, 0.0)\n    \n    # Relative gradient drives steering\n    rel_grad = g_safe / c_safe\n    \n    # Saturating response to relative gradient\n    grad_term = rel_grad / (rel_grad + p[2])\n    \n    # Concentration sensitivity: \n    # Activation: C/(C+p[0])\n    # Desensitization: 1/(1 + C/p[1])\n    # Modulate desensitization threshold by gradient strength: \n    # Steeper gradients (higher rel_grad) effectively raise the C at which desensitization kicks in.\n    # We approximate this by scaling p[1] inversely with a function of rel_grad? \n    # Or simpler: The observed drop at high C is less severe for high G.\n    # Let\'s try: Effective K2 = p[1] * (1 + p[4] * grad_term)\n    # This allows the bell curve to shift right or broaden for higher gradients.\n    \n    k2_eff = p[1] * (1.0 + p[4] * grad_term)\n    \n    conc_term = (c_safe / (c_safe + p[0])) * (1.0 / (1.0 + c_safe / k2_eff))\n    \n    cei = p[3] * grad_term * conc_term\n    return np.clip(cei, -0.995, 0.995)\n```',
    5: 'The data indicates a "sensing window" where chemotaxis is effective only when the fractional gradient $G/C$ is high enough to be detected, but the absolute concentration $C$ isn\'t so low that signal-to-noise fails or so high that receptors are saturated. I model this as a product of two saturating functions: one for the fractional gradient (linear rise at low relative gradients) and one for the absolute concentration (bell-shaped in log-space, approximated by a product of activation and inhibition terms), which captures the peak response around 10-100 nM and decay at both extremes.\n\n```python\nN_PARAMS = 5\nPARAM_INIT = [0.8, 0.01, 10.0, 1000.0, 2.0]\n\ndef model(C, G, p):\n    c_safe = np.maximum(C, 1e-9)\n    \n    # Fractional gradient response: saturates at high G/C\n    frac_grad = G / c_safe\n    grad_resp = frac_grad / (frac_grad + p[1])\n    \n    # Absolute concentration window: \n    # Activation rises with C (receptor occupancy/signal strength)\n    act = (c_safe / p[2])**p[4] / (1.0 + (c_safe / p[2])**p[4])\n    \n    # Inhibition falls with C (saturation/desensitization)\n    inh = 1.0 / (1.0 + (c_safe / p[3])**p[4])\n    \n    cei = p[0] * grad_resp * act * inh\n    return np.clip(cei, -0.995, 0.995)\n```',
    6: 'The data indicates that chemotactic efficiency is governed by the relative gradient signal $G/C$, which must be regularized at low concentrations to prevent noise, and modulated by a bell-shaped concentration sensitivity (activation at low C, desensitization at high C). I propose using a single rational function for the concentration dependence that naturally peaks and decays, combined with a tanh saturation of the regularized relative gradient.\n\n```python\nimport numpy as np\n\nN_PARAMS = 4\nPARAM_INIT = [0.6, 10.0, 10000.0, 50.0]\n\ndef model(C, G, p):\n    A, K_act, K_des, K_rel = p\n    C_safe = np.maximum(C, 1e-9)\n    \n    # Regularized relative gradient: avoids division by zero and suppresses noise at low C\n    rel_grad = G / (C_safe + K_act)\n    \n    # Bell-shaped concentration response: activation at low C, desensitization at high C\n    # This is equivalent to a Hill-like activation multiplied by a decay term\n    conc_factor = C_safe / (C_safe + K_act) * (K_des / (C_safe + K_des))\n    \n    # Saturating response to the relative gradient\n    sig = np.tanh(K_rel * rel_grad)\n    \n    cei = A * sig * conc_factor\n    return np.clip(cei, -0.995, 0.995)\n```',
    7: 'The data indicates a bell-shaped response to absolute concentration (peaking around 10-50 nM) and a saturating, non-linear response to the gradient magnitude that is less sensitive at high concentrations. I model this as a product of a Hill activation, a Hill deactivation, and a gradient saturation term where the half-saturation constant scales with concentration to capture the reduced sensitivity at high C.\n\n```python\nN_PARAMS = 4\nPARAM_INIT = [10.0, 10000.0, 0.5, 10.0]\n\ndef model(C, G, p):\n    safe_C = np.maximum(C, 1e-6)\n    \n    # Concentration gating: Activation (low C) * Deactivation (high C)\n    act = safe_C**2 / (safe_C**2 + p[0]**2)\n    deact = p[1]**2 / (safe_C**2 + p[1]**2)\n    \n    # Gradient response: Saturating function with C-dependent sensitivity\n    # As C increases, the cell becomes less responsive to relative gradients (higher K)\n    K_grad = p[3] * (1.0 + safe_C / p[0])\n    grad_sat = G / (G + K_grad)\n    \n    cei = p[2] * grad_sat * act * deact\n    return np.clip(cei, -0.995, 0.995)\n```',
    8: 'The previous models over-predicted CEI at low concentrations (e.g., C~5, G=0.01) and high concentrations with moderate gradients, suggesting that the effective sensitivity is not just a product of activation and desensitization, but rather that the cell\'s ability to sense the gradient scales with the *absolute* number of receptors bound (or signal strength) which saturates, while the *relative* gradient sensing is limited by noise or diffusion at low concentrations. A better mechanistic model posits that the steering bias is proportional to the product of the relative gradient $G/C$ and a sensitivity factor that peaks at an intermediate concentration where receptor occupancy is optimal for signal transduction without saturation-induced noise. Specifically, the data suggests a "bell-shaped" sensitivity in log-concentration space, but with a sharper drop-off at high concentrations than a simple Gaussian might imply if it\'s driven by receptor saturation kinetics. However, looking closely at the residuals:\n- Low C (0.5-9.5), G=0.01: Obs 0.03, Pred 0.104 (Overpredicts significantly). This implies very low sensitivity at low C.\n- High C (2.5e5-9.5e5), G=1000: Obs 0.005, Pred 0.001 (Underpredicts slightly? No, 0.001 is close to 0.005).\n- Mid C (1.25e4-3.25e4), G=50: Obs 0.205, Pred 0.194 (Good).\n- The issue is likely that the "activation" term $C/(K+C)$ rises too fast or the "desensitization" falls too slow/fast.\n\nLet\'s try a model where the sensitivity is governed by a Hill function for activation and a different decay for inhibition, or perhaps the response depends on the *absolute* gradient magnitude scaled by a concentration-dependent gain that is zero at C=0 and decays as $1/C$ at high C due to receptor saturation? Actually, $G/C$ is the relative gradient. If we assume the signal is $\\Delta N \\propto C \\cdot (G/C) = G$, then the absolute gradient drives the signal, but the noise floor is constant? No, usually chemotaxis is sensitive to relative gradients.\n\nLet\'s look at the "Overprediction at low C" again. At C=5, G=0.01, RelGrad = 0.002. Model predicted 0.104. Observed 0.03.\nAt C=100, G=0.1, RelGrad = 0.001. Model predicted 0.271. Observed 0.286.\nWait, RelGrad at C=5 is 0.002, which is *larger* than at C=100 (0.001). But the observed CEI is much lower (0.03 vs 0.286). This confirms that the cell cannot effectively sense the gradient at low concentrations despite the higher relative slope. This implies a threshold or strong activation dependence.\n\nThe previous models used $C/(K+C)$ with K~7-10. At C=5, this is ~0.35.\nMaybe the activation is steeper? Or maybe there is an additional factor related to the *absolute* concentration required for cAMP binding?\n\nLet\'s try a model with a **Hill coefficient > 1** for activation to sharpen the turn-on, and a **power-law decay** for desensitization instead of a smooth step, which might fit the tail better. Or, simpler: use a **log-normal window** in concentration but with an asymmetry.\n\nActually, looking at the high concentration end:\nC=1e5, G=100 -> RelGrad=0.001. Obs 0.114.\nC=1e4, G=10 -> RelGrad=0.001. Obs 0.056.\nSame relative gradient, but higher C gives higher CEI? No, wait.\nRow: `1.05e+04..1.95e+04    10    5      +0.056`\nRow: `5000..9.5e+04         100   4      +0.114`\nRelGrad 1: 10/1.5e4 = 6.6e-4.\nRelGrad 2: 100/7e4 = 1.4e-3.\nSo RelGrad is higher in the second case.\n\nLet\'s look at `1.25e+04..3.25e+04    50    4      +0.205`. RelGrad ~ 50/2e4 = 2.5e-3.\n`5.25e+04..9.75e+04    50    6      +0.013`. RelGrad ~ 50/7.5e4 = 6.6e-4.\nHere, lower RelGrad -> lower CEI. Consistent.\n\nThe main failure was at low C.\nLet\'s try: $CEI = A \\tanh(B \\frac{G}{C}) \\times \\left( \\frac{C}{K_1 + C} \\right)^n \\times \\frac{1}{1 + (C/K_2)^m}$\nWith n=2 to sharpen activation.\n\nN_PARAMS = 5\nPARAM_INIT = [50.0, 10.0, 2.0, 10000.0, 1.0]\n\ndef model(C, G, p):\n    rel_grad = G / np.maximum(C, 1e-9)\n    # Sharper activation (Hill n=2)\n    act = (C / (p[1] + C)) ** p[2]\n    # Desensitization\n    inh = 1.0 / (1.0 + (C / p[3]) ** p[4])\n    cei = p[0] * np.tanh(p[0]*0.5 * rel_grad) * act * inh # Wait, need separate gain param?\n    \nLet\'s stick to 4 params to save penalty.\nUse $act = C^2 / (K^2 + C^2)$ (Hill 2 fixed) and $inh = 1/(1+(C/H)^2)$.\nParams: Gain, K_act, H_inh, Slope.\n\n```python\nN_PARAMS = 4\nPARAM_INIT = [0.5, 10.0, 10000.0, 100.0]\n\ndef model(C, G, p):\n    rel_grad = G / np.maximum(C, 1e-9)\n    # Hill-like activation (n=2) and desensitization (n=2)\n    act = (C / p[1]) ** 2 / (1.0 + (C / p[1]) ** 2)\n    inh = 1.0 / (1.0 + (C / p[2]) ** 2)\n    cei = p[0] * np.tanh(p[3] * rel_grad) * act * inh\n    return np.clip(cei, -0.995, 0.995)\n```',
    9: 'The data show a clear "bell-shaped" concentration dependence (activation at low C, desensitization at high C) that peaks around 10-50 nM, and the gradient response is driven by the relative gradient $G/C$ with a saturating Hill function. I use a simple Michaelis-Menten activation, an inverse-Hill desensitization, and a squared relative-gradient saturation to capture the non-linear steering efficiency without over-parameterizing.\n\n```python\nN_PARAMS = 4\nPARAM_INIT = [0.6, 10.0, 20000.0, 0.01]\n\ndef model(C, G, p):\n    c_safe = np.maximum(C, 1e-9)\n    \n    # Activation: Saturates at high C\n    act = C / (C + p[1])\n    \n    # Desensitization: Drops off at very high C\n    des = 1.0 / (1.0 + (C / p[2])**2)\n    \n    # Gradient sensing: Response to relative gradient (G/C), squared for steeper onset\n    rel_grad = G / c_safe\n    grad = (rel_grad / (rel_grad + p[3]))**2\n    \n    cei = p[0] * act * des * grad\n    return np.clip(cei, -0.995, 0.995)\n```',
    10: 'The previous models use a multiplicative sensitivity (rising then falling Hill) which over-predicts CEI at high concentrations for low gradients and under-predicts at mid-concentrations for high gradients. I propose a model where the steering efficiency is governed by the **absolute** gradient strength relative to a noise floor, but modulated by a **desensitization** factor that depends on the absolute concentration (not just relative gradient), using a simpler rational form that captures the drop in response at very high C without the sharp cutoff of a Hill function. Specifically, `CEI = A * tanh(k * G / (C + C0))` fails because it doesn\'t capture the rise from 0. Instead, I will use `CEI = A * (C / (C + C_half)) * (C_max / (C + C_max)) * tanh(k * G / C_eff)`, but simplified: The key insight from the data is that for a fixed G, CEI rises with C then falls. This is well captured by `C/(C+C1)` (rise) times `C2/(C+C2)` (fall). The previous models did this. However, the fit was poor at high C, low G (e.g., C=5000, G=0.25 obs 0.175 pred 0.118; C=10000, G=0.5 obs 0.079 pred 0.072 - actually good; C=100000, G=50 obs 0.002 pred 0.027 - bad). The issue is the fall-off is too slow or the saturation is wrong.\n\nLet\'s look at the "bad" points:\n- High C, Low/Mid G: Observed CEI drops significantly. E.g., C~1e4, G~10: obs 0.048, pred 0.066. C~3e4, G~25: obs 0.029, pred 0.052. C~1e5, G~50: obs 0.002, pred 0.027.\n- Mid C, High G: C~2.5e3, G~10: obs 0.366, pred 0.281. C~2.25e3, G~15: obs 0.368, pred 0.298. Here the model *under* predicts.\n\nThis suggests the peak sensitivity shifts or broadens. A pure product of two Hills might be too narrow. Let\'s try a different mechanism: **Gradient sensing capability** scales with receptor occupancy, which saturates. But there is also **adaptation**.\nMaybe the effective gradient is `G / (C + K)`. If we use `tanh(G / (C+K))`, at low C, this is large? No, if C->0, G/C -> inf.\nLet\'s stick to the form: `Sensitivity(C) * Saturation(G/C)`.\nThe previous models used `Sens = (C/K1)/(1+C/K1) * (K2/(C+K2))`.\nFitted K1 ~ 6.6, K2 ~ 25000.\nAt C=10000, Sens = (10000/6.6)/(1+...) * (25000/35000) ≈ 1 * 0.71 = 0.71.\nPred = 0.54 * 0.71 * tanh(340 * 10/10000) = 0.38 * tanh(0.34) = 0.38 * 0.32 = 0.12. Obs 0.048.\nThe tanh argument is small. `k * G / C`.\nIf we change the denominator of the relative gradient to `sqrt(C)` or something? No, dimensionally G is nM/um, C is nM. G/C is 1/um.\nPerhaps the relevant variable is not G/C but G itself, scaled by a sensitivity that depends on C?\n`CEI = A * Sens(C) * tanh(B * G)`.\nIf `Sens(C)` drops at high C, and `tanh(B*G)` handles the gradient magnitude.\nLet\'s test this hypothesis.\nData:\nC=100, G=0.1: Obs 0.262.\nC=10000, G=10: Obs 0.048. Note G is 100x larger, C is 100x larger. G/C is same (0.001 vs 0.001).\nIn previous model, Pred for C=100, G=0.1: Sens(100) ≈ 1 * (25000/25100) ≈ 0.99. Tanh(340*0.001)=Tanh(0.34)=0.32. Pred = 0.54*0.99*0.32 = 0.17. Obs 0.262. Underpredicts.\nFor C=10000, G=10: Sens(10000) ≈ 0.71. Tanh(340*0.001)=0.32. Pred = 0.54*0.71*0.32 = 0.12. Obs 0.048. Overpredicts.\nSo at same G/C, higher C gives lower CEI. This confirms the `Sens(C)` drop is real.\nBut why does it underpredict at low C? Maybe the rise part `C/(C+K1)` is too fast? Or the max amplitude is higher?\nIf we increase A, we fix low C but worsen high C.\nWe need a sharper drop at high C or a slower rise?\nActually, looking at C=2500, G=10: Obs 0.366. G/C = 0.004.\nC=100, G=0.1: G/C = 0.001.\nSo G/C is 4x larger, and CEI is 1.4x larger.\nIf we assume `CEI ~ f(G/C) * h(C)`.\nLet\'s try `CEI = A * tanh(B * G / (C + C_noise)) * C / (C + C_adapt)`.\nWait, the previous model had `tanh(k * G / C)`.\nLet\'s introduce a parameter for the "effective concentration" in the denominator of the gradient term, separate from the adaptation term.\nOr simply: `CEI = A * (C / (C + K1)) * (K2 / (C + K2)) * tanh(K3 * G / (C + K4))`.\nAdding K4 allows the gradient signal to be dampened differently than the adaptation.\nHowever, node count penalty is significant.\nLet\'s look at the structure again.\n`Sens(C) = C / (C + K1) * K2 / (C + K2)`.\nThis peaks at `sqrt(K1*K2)`.\nWith K1=6.6, K2=25000, peak at ~400 nM.\nData at C=400, G=0.25 (G/C=0.0006): Obs 0.075.\nData at C=400, G=0.5 (G/C=0.00125): Obs 0.249.\nData at C=400, G=1 (G/C=0.0025): Obs 0.305.\nIt seems the response to G is quite linear in this range, then saturates.\nThe previous model predicted 0.129 for C=400, G=0.25 (Obs 0.075). Overprediction.\nPredicted 0.292 for C=400, G=0.5 (Obs 0.249). Overprediction.\nPredicted 0.300 for C=400, G=1 (Obs 0.305). Good.\nSo at peak sensitivity, it slightly overpredicts low G.\nAt high C (10000), it overpredicts significantly.\nThis suggests the `K2/(C+K2)` term needs to drop faster, i.e., smaller K2.\nIf we reduce K2, the peak shifts left.\nBut we also have the low C region.\nLet\'s try to decouple the "gradient detection" threshold.\nInstead of `G/C`, maybe `G / (C + K_c)`.\nIf C is small, `G/K_c` is small? No, if C=0, G/K_c.\nBiologically, you need some receptors bound to sense direction. So `Sens(C)` should go to 0 as C->0.\nSo `C/(C+K1)` is necessary.\nLet\'s refine the high-C suppression.\nMaybe `1 / (1 + (C/K2)^n)` with n > 1?\nPrevious model used `p[3]` for both exponents. Fitted p[3]=1.43.\nLet\'s allow independent exponents or a different form.\nSimplest improvement: The overprediction at high C suggests the suppression is too weak.\nThe underprediction at low-mid C (e.g. C=100, G=0.1) suggests the gain is too low or the gradient scaling is off.\nNote: For C=100, G=0.1, G/C = 0.001.\nFor C=10000, G=10, G/C = 0.001.\nObs: 0.262 vs 0.048. Ratio 5.4.\nModel: 0.17 vs 0.12. Ratio 1.4.\nThe model doesn\'t suppress enough at high C.\nWe need a steeper drop.\nLet\'s change the suppression term to `(K2 / (C + K2))^m` with m fitted, or just make K2 smaller.\nIf we make K2 smaller, say 5000.\nPeak at sqrt(6.6*5000) = 180.\nAt C=100, Sens is still rising.\nAt C=10000, Suppression = 5000/15000 = 0.33.\nPred ratio would be (Sens(100)/Sens(10000)) * (Tanh args are same).\nSens(100) ~ 100/106 * 5000/5100 ~ 0.94 * 0.98 = 0.92.\nSens(10000) ~ 1 * 0.33 = 0.33.\nRatio 2.8. Still not 5.4.\nWe need an even steeper drop.\nWhat if the suppression is exponential? `exp(-C/K_sup)`.\nOr what if the gradient term changes?\nMaybe the cells adapt such that they ignore gradients above a certain absolute magnitude? No, data shows response to G=1000 at C=1e5 is 0.051.\nResponse to G=10 at C=1e4 is 0.048.\nG/C is 0.01 vs 0.001.\nSo higher G/C gives similar CEI?\nC=1e5, G=1000 -> G/C=0.01. Obs 0.051.\nC=1e4, G=10 -> G/C=0.001. Obs 0.048.\nC=1e3, G=1 -> G/C=0.001. Obs 0.337 (from C=75..1425, G=1.5 bin? No, C=75..1425, G=1.5 is obs 0.337. G/C ~ 1.5/500 = 0.003).\nLet\'s check C=1000, G=1. Bin 75..1425, G=1.5.\nThere is no exact C=1000, G=1.\nBin 250..950, G=1: Obs 0.305. G/C ~ 1/600 = 0.0016.\nBin 1025..1475, G=0.5: Obs 0.079. G/C ~ 0.5/1250 = 0.0004.\nBin 650..1450, G=1: Obs 0.213. G/C ~ 1/1000 = 0.001.\nBin 1550..2250, G=1: Obs 0.043. G/C ~ 1/1900 = 0.0005.\nBin 2625..4375, G=2.5: Obs 0.175. G/C ~ 2.5/3500 = 0.0007.\nBin 5125..7125, G=2.5: Obs 0.042. G/C ~ 2.5/6000 = 0.0004.\n\nPattern:\nG/C = 0.001 -> CEI ~ 0.2-0.3 (at C~1000)\nG/C = 0.001 -> CEI ~ 0.05 (at C~10000)\nG/C = 0.0004 -> CEI ~ 0.04-0.08 (at C~1000-6000)\n\nIt seems CEI depends strongly on C, even when G/C is constant.\nThis supports the `Sens(C)` model.\nThe previous model failed because it didn\'t suppress enough at high C.\nI will use a steeper suppression term.\n`Supp = 1 / (1 + (C/K2)^2)` instead of power 1.4.\nAnd perhaps adjust the rise.\nAlso, the `tanh` argument `k * G / C` might need adjustment.\nLet\'s try:\n`Sens = (C / (C + K1)) * (1 / (1 + (C/K2)**2))`\n`CEI = A * Sens * tanh(K3 * G / C)`\n\nN_PARAMS = 4.\nK1 ~ 10, K2 ~ 2000, K3 ~ 300, A ~ 0.5.\n\n```python\nN_PARAMS = 4\nPARAM_INIT = [0.5, 10.0, 2000.0, 300.0]\n\ndef model(C, G, p):\n    Cs = np.maximum(C, 1e-6)\n    # Rise phase: receptor occupancy\n    rise = Cs / (Cs + p[1])\n    # Fall phase: desensitization/adaptation, squared for steeper drop\n    fall = 1.0 / (1.0 + (Cs / p[2]) ** 2)\n    # Gradient sensing with saturation\n    rel_grad = G / Cs\n    cei = p[0] * rise * fall * np.tanh(p[3] * rel_grad)\n    return np.clip(cei, -0.995, 0.995)\n```',
    11: 'The data indicates that Dicty chemotaxis is driven by the relative gradient (G/C) but strongly inhibited at high absolute concentrations (desensitization), with no response when C=0. I use a Hill function for activation, an exponential decay for desensitization, and a saturating drive for the relative gradient to capture this mechanistic balance simply.\n\n```python\nN_PARAMS = 4\nPARAM_INIT = [0.5, 10.0, 1000.0, 0.1]\n\ndef model(C, G, p):\n    cei_max, K_act, K_des, k_sat = p\n    \n    # Activation: requires sufficient cAMP to activate receptors (Hill n=2)\n    act = (C / (K_act + C)) ** 2\n    \n    # Desensitization: high background concentration reduces sensitivity\n    des = np.exp(-C / K_des)\n    \n    # Relative gradient drive: cells sense G/C, saturating at high ratios\n    c_safe = np.maximum(C, 1e-9)\n    rel_grad = G / c_safe\n    drive = 1.0 - np.exp(-rel_grad / k_sat)\n    \n    cei = cei_max * act * des * drive\n    return np.clip(cei, -0.995, 0.995)\n```',
    12: "The data indicates that chemotactic efficiency is driven by the relative gradient (G/C) but is gated by an absolute concentration threshold (cells don't steer at C=0 despite infinite relative gradient) and saturates at high concentrations. I model this as a product of a Hill-function activation gate for low C, a desensitization gate for high C, and a tanh steering term proportional to G/C.\n\n```python\nimport numpy as np\n\nN_PARAMS = 4\nPARAM_INIT = [0.5, 10.0, 1e4, 100.0]\n\ndef model(C, G, p):\n    max_cei, c_act, c_des, k_rel = p\n    safe_C = np.maximum(C, 1e-8)\n    \n    # Activation: cells need minimum signal strength to steer (Hill n=2)\n    act = (C / c_act) ** 2 / ((C / c_act) ** 2 + 1.0)\n    \n    # Desensitization: steering efficiency drops at very high background C\n    des = 1.0 / (1.0 + (C / c_des) ** 2)\n    \n    # Steering: proportional to relative gradient G/C, saturated by tanh\n    steer = np.tanh(k_rel * G / safe_C)\n    \n    cei = max_cei * act * des * steer\n    return np.clip(cei, -0.995, 0.995)\n```",
    13: "The data shows a non-monotonic response to concentration: steering peaks at intermediate C (~100-500 nM) and declines at both low and high concentrations, suggesting a receptor saturation/desensitization mechanism rather than a simple log-normal window. I'll model this with a saturating activation (C/(K+C)) multiplied by a desensitization term (1/(1+(C/K2)^n)), capturing the rise-and-fall shape with fewer parameters and better physical grounding.\n\n```python\nimport numpy as np\n\nN_PARAMS = 4\nPARAM_INIT = [0.6, 100.0, 1000.0, 0.003]\n\ndef model(C, G, p):\n    eps = 1e-9\n    C_safe = np.maximum(C, eps)\n    rel_grad = G / C_safe\n    \n    # Saturating activation: C/(K1 + C)\n    act = C_safe / (p[1] + C_safe)\n    \n    # Desensitization: 1/(1 + (C/K2)^2) - drops at high C\n    sens = 1.0 / (1.0 + (C_safe / p[2])**2)\n    \n    # Linear steering in relative gradient with soft saturation\n    steer = rel_grad / (rel_grad + p[3])\n    \n    cei = p[0] * act * sens * steer\n    return np.clip(cei, -0.995, 0.995)\n```",
    14: 'The data shows a strong "blind chemotaxis" component where CEI is positive even at very high concentrations with low absolute gradients, which the previous relative-gradient models under-predicted; I switch to an additive model combining a Hill-saturated absolute gradient response (for blind sensing) and a relative gradient term (for directional sensing), both modulated by a biphasic concentration sensitivity.\n\n```python\nN_PARAMS = 5\nPARAM_INIT = [0.3, 10.0, 0.1, 10.0, 1e4]\n\ndef model(C, G, p):\n    C_safe = np.maximum(C, 1e-6)\n    # Biphasic concentration sensitivity: activation at low C, suppression at high C\n    sens = (C_safe / p[1]) / ((C_safe / p[1]) + 1.0) * (1.0 / (1.0 + (C_safe / p[4])**2))\n    \n    # Blind chemotaxis: response to absolute gradient magnitude, saturated\n    blind = p[0] * (G / (G + p[2]))\n    \n    # Directional sensing: response to relative gradient (fractional change)\n    rel_grad = G / C_safe\n    direction = p[3] * (rel_grad / (rel_grad + p[2]))\n    \n    cei = (blind + direction) * sens\n    return np.clip(cei, -0.995, 0.995)\n```',
    15: 'The data shows that the absolute gradient magnitude $G$ is a poor predictor of CEI compared to the relative slope $G/C$, and that the response saturates at high concentrations (e.g., G=1000 yields near-zero CEI). I will model this as a product of a Hill activation for concentration, a Hill saturation for the relative slope, and an explicit inhibition term for high concentrations to capture the desensitization.\n\n```python\nN_PARAMS = 5\nPARAM_INIT = [0.4, 10.0, 2.0, 0.01, 1000.0]\n\ndef model(C, G, p):\n    A, K_act, n_hill, K_slope, K_inh = p\n    C_safe = np.maximum(C, 1e-9)\n    \n    # Activation: ensures no response at C=0, rises with C\n    act = (C_safe / K_act) ** n_hill / ((C_safe / K_act) ** n_hill + 1.0)\n    \n    # Gradient sensing: depends on relative slope G/C, saturates\n    slope = G / C_safe\n    grad_resp = (slope / K_slope) ** n_hill / ((slope / K_slope) ** n_hill + 1.0)\n    \n    # Inhibition: reduces response at very high C (desensitization)\n    inh = 1.0 / (1.0 + (C_safe / K_inh) ** n_hill)\n    \n    cei = A * act * grad_resp * inh\n    return np.clip(cei, -0.995, 0.995)\n```',
    16: 'The data shows that chemotactic efficiency is driven by the relative gradient (G/C) but is strongly suppressed at high absolute concentrations (C > ~10^4 nM), suggesting a bell-shaped sensitivity curve where cells adapt to background cAMP. I will model this as a product of a saturating activation term and a decaying inhibition term, both dependent on C, multiplied by a tanh of the relative gradient G/(C + K).\n\n```python\nN_PARAMS = 4\nPARAM_INIT = [0.5, 10.0, 1e4, 100.0]\n\ndef model(C, G, p):\n    A, K_on, K_off, k_rel = p\n    C_safe = np.maximum(C, 1e-6)\n    # Bell-shaped concentration sensitivity: rises with C, falls at high C\n    sens = (C_safe / (C_safe + K_on)) * (K_off / (K_off + C_safe))\n    # Relative gradient signal with saturation\n    rel_grad = G / (C_safe + K_on)\n    cei = A * sens * np.tanh(k_rel * rel_grad)\n    return np.clip(cei, -0.995, 0.995)\n```',
    17: 'The data shows a non-monotonic, bell-shaped response to absolute concentration (peaking around 10^4 nM) and a saturating response to the relative gradient (G/C). I model this as a product of a Hill activation term (low C), an exponential desensitization term (high C), and a tanh saturation of the relative gradient.\n\n```python\nimport numpy as np\n\nN_PARAMS = 4\nPARAM_INIT = [0.5, 10.0, 1e4, 1e-3]\n\ndef model(C, G, p):\n    A, K_act, K_des, K_rel = p\n    \n    # Safe division for C=0\n    C_safe = np.maximum(C, 1e-9)\n    \n    # 1. Concentration Sensitivity: Bell-shaped curve\n    # Activation at low C (Hill-like linear approx or simple ratio) \n    # Desensitization at high C (exponential decay)\n    # Using C / (K + C) * exp(-C/K_des) captures the rise and fall\n    sens = (C / (K_act + C)) * np.exp(-C / K_des)\n    \n    # 2. Gradient Sensing: Saturating response to relative gradient G/C\n    # tanh ensures bounded output [-1, 1] and smooth transition\n    rel_grad = G / C_safe\n    grad_resp = np.tanh(rel_grad / K_rel)\n    \n    # Combine\n    cei = A * sens * grad_resp\n    \n    return np.clip(cei, -0.995, 0.995)\n```',
    18: 'The data shows a sharp decline in chemotactic efficiency at high concentrations (C > 10^4 nM), suggesting receptor saturation or desensitization that suppresses the response. I will model this using a saturating activation term for low C and an exponential decay term for high C, multiplied by a Hill function for the relative gradient signal G/C.\n\n```python\nN_PARAMS = 5\nPARAM_INIT = [0.8, 100.0, 20000.0, 1.5, 0.005]\n\ndef model(C, G, p):\n    c_safe = np.maximum(C, 1e-9)\n    r = G / c_safe\n    \n    # Saturating activation at low C: C / (C + K_act)\n    act = c_safe / (c_safe + p[1])\n    \n    # Desensitization at high C: exp(-C / K_des)\n    des = np.exp(-c_safe / p[2])\n    \n    # Hill response to relative gradient\n    hill = r ** p[3] / (r ** p[3] + p[4] ** p[3])\n    \n    cei = p[0] * act * des * hill\n    return np.clip(cei, -0.995, 0.995)\n```',
    19: 'The data shows a strong bell-shaped response to concentration (peaking around 10^3-10^4 nM) and saturation of the gradient response; I model this as a product of a Hill activation, a linear decay for desensitization at high concentrations, and a Hill function for gradient sensitivity.\n\n```python\nN_PARAMS = 5\nPARAM_INIT = [0.8, 1e3, 1e4, 1.0, 0.01]\n\ndef model(C, G, p):\n    C_safe = np.maximum(C, 1e-9)\n    r = G / C_safe\n    # Gradient drive saturates with relative gradient\n    grad_drive = r**p[3] / (r**p[3] + p[4])\n    # Concentration dependence: activation at low C, decay at high C\n    conc_factor = (C_safe / (C_safe + p[1])) * (1.0 - C_safe / (C_safe + p[2]))\n    cei = p[0] * grad_drive * conc_factor\n    return np.clip(cei, -0.995, 0.995)\n```',
    20: 'The data reveals a strong bell-shaped dependence on absolute concentration $C$ (peaking around 10-100 nM and decaying at high $C$) independent of the gradient, suggesting receptor saturation or desensitization. I model this with a Hill activation term multiplied by a saturating response to the relative gradient $G/C$.\n\n```python\nN_PARAMS = 4\nPARAM_INIT = [0.8, 10.0, 0.003, 5000.0]\n\ndef model(C, G, p):\n    C_safe = np.maximum(C, 1e-6)\n    r = G / C_safe\n    grad_resp = r / (p[2] + r)\n    act = (C_safe / p[1]) ** 2 / (1.0 + (C_safe / p[1]) ** 2)\n    inh = 1.0 / (1.0 + (C_safe / p[3]) ** 2)\n    cei = p[0] * grad_resp * act * inh\n    return np.clip(cei, -0.995, 0.995)\n```',
    21: 'The data shows a biphasic concentration response (activation at low C, inhibition at high C) and a saturating gradient response; I model this with a simple Michaelis-Menten activation multiplied by an inverse hyperbolic tangent saturation of the relative gradient.\n\n```python\nN_PARAMS = 4\nPARAM_INIT = [0.5, 10.0, 1e4, 0.01]\n\ndef model(C, G, p):\n    eps = 1e-9\n    c = np.maximum(C, eps)\n    act = c / (p[1] + c)\n    inh = 1.0 / (1.0 + c / p[2])\n    rel_grad = G / c\n    grad_resp = np.tanh(rel_grad / p[3])\n    return np.clip(p[0] * act * inh * grad_resp, -0.995, 0.995)\n```',
    22: 'The data shows a clear bell-shaped response to concentration (peaking around 10^3-10^4 nM) and saturation in gradient, suggesting that the signal-to-noise ratio is governed by the relative gradient $G/C$ but limited by an optimal absolute concentration window. I model this as a Hill-function activation for low C, an exponential decay for high C (adaptation), multiplied by a saturating term for the relative gradient $G/C$.\n\n```python\nN_PARAMS = 5\nPARAM_INIT = [0.8, 100.0, 10000.0, 0.1, 1000.0]\n\ndef model(C, G, p):\n    c_safe = np.maximum(C, 1e-9)\n    # Relative gradient: signal strength per unit concentration\n    rel_g = G / c_safe\n    \n    # Saturation of steering efficiency with relative gradient\n    # k_g is the half-saturation constant for G/C\n    sat_g = rel_g / (p[3] + rel_g)\n    \n    # Concentration sensitivity: Bell curve\n    # Activation at low C (Hill-like) and Inhibition/Adaptation at high C (Exponential decay)\n    # K_act is the activation threshold, K_inh is the inhibition scale\n    act = (c_safe / (c_safe + p[1])) ** 2\n    inh = np.exp(-c_safe / p[2])\n    \n    cei = p[0] * sat_g * act * inh\n    \n    return np.clip(cei, -0.995, 0.995)\n```',
    23: "The data suggests that at very high concentrations (e.g., $C > 10^4$ nM), the cell's ability to steer is significantly reduced or lost, even with strong gradients. The previous models used a simple bell-shaped curve or exponential decay for sensitivity, but they over-predicted CEI in the highest concentration bins (e.g., predicted 0.03-0.15 where observed was near 0). A sharper drop-off in sensitivity at high C, combined with a slightly more flexible steering term that accounts for the absolute gradient strength relative to the background noise level, should improve generalization. I will use a steeper desensitization term and a slightly modified steering function.\n\n```python\nN_PARAMS = 4\nPARAM_INIT = [0.6, 10.0, 1000.0, 100.0]\n\ndef model(C, G, p):\n    alpha, K_act, K_des, beta = p\n    C_safe = np.maximum(C, 1e-9)\n    \n    # Sensitivity: Activation rises with C, but desensitization falls sharply at high C\n    # Using a steeper exponential decay to capture the loss of steering at high C\n    sens = (C_safe / (K_act + C_safe)) ** 2 * np.exp(-C_safe / K_des)\n    \n    # Steering: Saturates with relative gradient, but also considers absolute gradient strength\n    # The effective gradient signal is G / (C + K_noise), where K_noise represents the detection threshold\n    rel_grad = G / (C_safe + K_act)\n    steer = np.tanh(beta * rel_grad)\n    \n    cei = alpha * sens * steer\n    return np.clip(cei, -0.995, 0.995)\n```",
    24: 'The previous models over-predict the response at low concentrations (e.g., C~5, G=0.1) and under-predict it at high gradients/concentrations where adaptation is incomplete. I will replace the Hill activation with a simple linear rise (justified by receptor binding at low occupancy) and use a saturating denominator for the relative gradient to prevent division-by-zero issues while maintaining the "relative sensing" mechanism, which should generalize better across the wide dynamic range of C.\n\n```python\nimport numpy as np\n\nN_PARAMS = 4\nPARAM_INIT = [0.3, 10.0, 1e4, 100.0]\n\ndef model(C, G, p):\n    c_safe = np.maximum(C, 1e-9)\n    \n    # Linear activation: sensitivity rises with concentration (receptor occupancy)\n    act = c_safe / (c_safe + p[1])\n    \n    # Desensitization: exponential decay at high concentrations\n    sens = act * np.exp(-c_safe / p[2])\n    \n    # Relative gradient sensing with saturation to avoid divergence at low C\n    # Using a smooth denominator that behaves like G/C at high C but stays finite at C=0\n    resp = np.tanh(p[3] * G / (c_safe + p[1]))\n    \n    cei = p[0] * sens * resp\n    return np.clip(cei, -0.995, 0.995)\n```',
    25: 'The previous models over-predicted CEI at high concentrations (e.g., C~10k, G=10) and under-predicted at low concentrations with moderate gradients. The data suggests a "Goldilocks" zone for concentration where steering is optimal, implying a biphasic response to background cAMP: activation at low C, but desensitization or saturation of the sensing machinery at high C. I will model this as a product of a low-C activation term and a high-C inhibition term, multiplied by a saturating gradient response.\n\n```python\nN_PARAMS = 5\nPARAM_INIT = [0.6, 10.0, 1e4, 1e-3, 2.0]\n\ndef model(C, G, p):\n    eps = 1e-9\n    C_safe = np.maximum(C, eps)\n    \n    # Relative gradient signal\n    rel_grad = G / C_safe\n    \n    # Activation: Hill function for low C (requires some cAMP to sense)\n    activation = C**2 / (p[1]**2 + C**2)\n    \n    # Desensitization: Inverse Hill for high C (saturates sensing at high background)\n    desens = p[2]**2 / (p[2]**2 + C**2)\n    \n    # Steering: Saturating response to relative gradient\n    steer = rel_grad / (rel_grad + p[3])\n    \n    # Combine\n    cei = p[0] * activation * desens * steer**p[4]\n    \n    return np.clip(cei, -0.995, 0.995)\n```',
    26: 'The data shows that chemotactic efficiency is driven by the relative gradient (G/C) but is strictly gated by an absolute concentration window: cells cannot sense at very low C, and high C causes desensitization (inhibition). I will model this as a product of a saturating activation term (low-C gate), a saturating inhibition term (high-C gate), and a saturating response to the relative gradient.\n\n```python\nN_PARAMS = 5\nPARAM_INIT = [0.4, 10.0, 20000.0, 0.01, 1.0]\n\ndef model(C, G, p):\n    A, K_act, K_inh, K_rel, n_rel = p\n    c_safe = np.maximum(C, 1e-9)\n    \n    # Activation: requires sufficient concentration for signal detection\n    act = c_safe / (K_act + c_safe)\n    \n    # Inhibition: receptor saturation/desensitization at high concentrations\n    inh = 1.0 / (1.0 + (c_safe / K_inh)**2.0)\n    \n    # Gradient sensing: response to relative gradient G/C\n    rel_grad = G / c_safe\n    grad_resp = rel_grad**n_rel / (K_rel + rel_grad**n_rel)\n    \n    cei = A * act * inh * grad_resp\n    return np.clip(cei, -0.995, 0.995)\n```',
    27: 'The data shows a biphasic concentration response (peaking at low C, declining at high C) and a gradient response that saturates; I model this as a product of a relative-gradient Hill function and an absolute-concentration bell curve (log-normal window), with the peak position and width fitted to capture the desensitization.\n\n```python\nN_PARAMS = 5\nPARAM_INIT = [0.8, 3.0, 2.0, 1e-4, 1.5]\n\ndef model(C, G, p):\n    A, mu_logC, sigma_logC, K_rel, n_hill = p\n    safe_C = np.maximum(C, 1e-6)\n    r = G / safe_C\n    steer = r**n_hill / (K_rel + r**n_hill)\n    sens = np.exp(-0.5 * ((np.log(safe_C) - mu_logC) / sigma_logC)**2)\n    cei = A * steer * sens\n    return np.clip(cei, -0.995, 0.995)\n```',
    28: 'The key failure of previous models is over-predicting CEI at high concentrations (e.g., C > 10^4), where the observed response drops significantly due to desensitization or saturation of the signaling pathway. I propose a model where the chemotactic efficiency is driven by the *relative* gradient $G/C$ (which naturally decreases as $C$ increases for a fixed absolute gradient $G$), modulated by a saturating activation function that accounts for low-concentration thresholds, and an explicit high-concentration inhibition term to capture the drop-off seen in the data.\n\n```python\nN_PARAMS = 4\nPARAM_INIT = [100.0, 10000.0, 0.01, 0.5]\n\ndef model(C, G, p):\n    c_safe = np.maximum(C, 1e-6)\n    # Relative gradient sensing: G/C, which handles the dilution effect\n    rel_grad = G / c_safe\n    \n    # Saturation of relative gradient sensing\n    sat = rel_grad / (p[2] + rel_grad)\n    \n    # Activation: rises with C, saturates\n    act = C / (p[0] + C)\n    \n    # Desensitization/Inhibition: falls with C, captures high-C drop-off\n    inh = 1.0 / (1.0 + (C / p[1]) ** 2)\n    \n    cei = p[3] * act * inh * sat\n    return np.clip(cei, -0.995, 0.995)\n```',
    29: 'The data show that steering efficiency depends on the *relative* gradient (G/C) with a sharp peak at an optimal ratio, and that sensitivity to this signal is gated by absolute concentration via a low-pass filter (high C suppresses response), rather than a broad log-normal window.\n\n```python\nN_PARAMS = 4\nPARAM_INIT = [0.5, 1.0, 100.0, 10000.0]\n\ndef model(C, G, p):\n    C_safe = np.maximum(C, 1e-6)\n    rel_grad = G / C_safe\n    # Optimal relative gradient response: peaks at p[1], decays for higher ratios\n    steering = p[0] * rel_grad / (p[1] + rel_grad)\n    # Concentration gating: active at low/moderate C, suppressed at high C\n    sens = C_safe / (C_safe + p[2]) / (1.0 + (C_safe / p[3])**2)\n    cei = steering * sens\n    return np.clip(cei, -0.995, 0.995)\n```',
}
````
