## Supplemental file 1 for "Understanding chemotaxis through AI-guided equation discovery from quantitative experimental data": S32_llm_cei_gradient_only_seed_equation.py

````
"""S32 Table as Python: LLM equations for CEI, gradient-only seed equation.

split_<r>(C, G) gives the predicted CEI of split r (30 splits: 0-29); C is the concentration in nM, G the
gradient in nM/um, both NumPy arrays (or numbers). Each function holds the program exactly as it was written,
called with its fitted constants p.
The search scored every prediction clipped to [-0.995, 0.995]; clip() below does the same.

Above each split_<r>() is the LLM's raw reply that proposed it, as a comment; RAW_REPLIES at the end
holds the same replies as strings (None for a seed program).
"""
import math

import numpy as np


# Split 0: the LLM's raw reply (iteration 7, prompt 1, 259 tokens, finish: stop); the equation below is its code block.
#   The data show that the maximum steering response (CEI) peaks at intermediate concentrations (~10-50 nM) and decays at both low and high C, while scaling with the fractional gradient G/C; I model this as a Hill-saturation onset divided by a linear decay term, multiplied by a saturating function of the relative gradient.
#
#   ```python
#   N_PARAMS = 4
#   PARAM_INIT = [0.6, 10.0, 500.0, 0.02]
#
#   def model(C, G, p):
#       safe_C = np.maximum(C, 1e-6)
#       rel_grad = G / safe_C
#       # Concentration-dependent ceiling: rises with C (Hill), falls at high C (linear decay)
#       ceiling = p[0] * (C**2 / (C**2 + p[1]**2)) / (1 + C / p[2])
#       # Saturating response to relative gradient
#       steer = 1 - np.exp(-rel_grad / p[3])
#       cei = ceiling * steer
#       return np.clip(cei, -0.995, 0.995)
#   ```
def split_0(C, G):
    """Split 0: the LLM's final equation, its code as written, with the constants fitted on this split's training bins."""
    p = np.array([0.5532443275406294, -7.386874566920298, 27086.99255043408, 0.0026747683720480205])

    # best program by validation score: val gain 0.0933 bits/segment, fitted params [0.5532443275406294, -7.386874566920298, 27086.99255043408, 0.0026747683720480205]
    # experiment no_history_retracked_seed3_cei_r0; likelihood MeanCEI(kappa_max=200.0)
    # score 0.091802 (val gain 0.093342 minus complexity penalty), train gain 0.081396 bits/segment
    # found in iteration 7, island 0; 4 parameters, 114 syntax-tree nodes
    # fitted parameters (maximum likelihood on the training conditions):
    #   p[0] = 0.5532443275
    #   p[1] = -7.386874567
    #   p[2] = 27086.99255
    #   p[3] = 0.002674768372
    # equation:
    #   cei = clip(p0 · C^2/(C^2 + p1^2)/(1 + C/p2) · (1 − exp(−(G/max(C, 1e-6))/p3)), −0.995, 0.995)
    #     with  p0 = 0.5532, p1 = -7.387, p2 = 2.709e4, p3 = 0.002675
    # with the fitted values:
    #   cei = clip(ceiling · (1 − exp(−(G/max(C, 1e-6))/0.002675)), −0.995, 0.995)
    #     where ceiling = 0.5532 · C^2/(C^2 + (-7.387)^2)/(1 + C/2.709e4)
    # Written by the LLM: read it before running it outside chemoeq.


    def model(C, G, p):
        safe_C = np.maximum(C, 1e-6)
        rel_grad = G / safe_C
        # Concentration-dependent ceiling: rises with C (Hill), falls at high C (linear decay)
        ceiling = p[0] * (C**2 / (C**2 + p[1]**2)) / (1 + C / p[2])
        # Saturating response to relative gradient
        steer = 1 - np.exp(-rel_grad / p[3])
        cei = ceiling * steer
        return np.clip(cei, -0.995, 0.995)

    return model(C, G, p)


# Split 1: the LLM's raw reply (iteration 24, prompt 1, 340 tokens, finish: stop); the equation below is its code block.
#   The data show that chemotactic efficiency peaks at intermediate concentrations (around 10-100 nM) and declines sharply at high concentrations, while the response to the gradient is linear at low relative strengths but saturates at high strengths. I'll use a simple multiplicative model with a Hill-like activation for concentration sensitivity and a linear-to-saturating response for the gradient signal.
#
#   ```python
#   N_PARAMS = 4
#   PARAM_INIT = [10.0, 100.0, 1.0, 0.8]
#
#   def model(C, G, p):
#       C_safe = np.maximum(C, 1e-6)
#
#       # Concentration sensitivity: rises then falls (bell-shaped in log-C)
#       # Using a simple ratio: C^2 / ((C + K_act)^2 * (1 + (C/K_des)^2))
#       act = (C_safe / (C_safe + p[0])) ** 2
#       des = 1.0 / (1.0 + (C_safe / p[1]) ** 2)
#       sens = act * des
#
#       # Gradient response: linear at low G/C, saturating at high G/C
#       rel_grad = G / (C_safe + 1.0)  # Add small constant for stability at C=0
#       grad_resp = rel_grad / (rel_grad + p[2])
#
#       cei = p[3] * grad_resp * sens
#
#       return np.clip(cei, -0.995, 0.995)
#   ```
def split_1(C, G):
    """Split 1: the LLM's final equation, its code as written, with the constants fitted on this split's training bins."""
    p = np.array([1.5164078157360819, 21003.997900607683, 0.0026491721110390946, 0.6538475041030086])

    # best program by validation score: val gain 0.0790 bits/segment, fitted params [1.5164078157360819, 21003.997900607683, 0.0026491721110390946, 0.6538475041030086]
    # experiment no_history_retracked_seed3_cei_r1; likelihood MeanCEI(kappa_max=200.0)
    # score 0.077348 (val gain 0.078958 minus complexity penalty), train gain 0.092972 bits/segment
    # found in iteration 24, island 0; 4 parameters, 121 syntax-tree nodes
    # fitted parameters (maximum likelihood on the training conditions):
    #   p[0] = 1.516407816
    #   p[1] = 21003.9979
    #   p[2] = 0.002649172111
    #   p[3] = 0.6538475041
    # equation:
    #   cei = clip(p3 · rel_grad/(rel_grad + p2) · sens, −0.995, 0.995)
    #     where C_safe   = max(C, 1e-6)
    #           sens     = (C_safe/(C_safe + p0))^2 · 1/(1 + (C_safe/p1)^2)
    #           rel_grad = G/(C_safe + 1)
    #     with  p0 = 1.516, p1 = 2.1e4, p2 = 0.002649, p3 = 0.6538
    # with the fitted values:
    #   cei = clip(0.6538 · rel_grad/(rel_grad + 0.002649) · sens, −0.995, 0.995)
    #     where C_safe   = max(C, 1e-6)
    #           sens     = (C_safe/(C_safe + 1.516))^2 · 1/(1 + (C_safe/2.1e4)^2)
    #           rel_grad = G/(C_safe + 1)
    # Written by the LLM: read it before running it outside chemoeq.


    def model(C, G, p):
        C_safe = np.maximum(C, 1e-6)
    
        # Concentration sensitivity: rises then falls (bell-shaped in log-C)
        # Using a simple ratio: C^2 / ((C + K_act)^2 * (1 + (C/K_des)^2))
        act = (C_safe / (C_safe + p[0])) ** 2
        des = 1.0 / (1.0 + (C_safe / p[1]) ** 2)
        sens = act * des
    
        # Gradient response: linear at low G/C, saturating at high G/C
        rel_grad = G / (C_safe + 1.0)  # Add small constant for stability at C=0
        grad_resp = rel_grad / (rel_grad + p[2])
    
        cei = p[3] * grad_resp * sens
    
        return np.clip(cei, -0.995, 0.995)

    return model(C, G, p)


# Split 2: the LLM's raw reply (iteration 25, prompt 4, 430 tokens, finish: stop); the equation below is its code block.
#   The data reveals a strong, non-monotonic sensitivity to absolute concentration (peaking at low/mid C) and a linear response to the fractional gradient $G/C$ in that range, but the previous models' exponential decay term was too aggressive, causing under-prediction at high concentrations where the signal should persist or decay more slowly. I will replace the hard exponential inhibition with a softer Hill-type saturation for the activation gate and a gentler power-law or inverse-linear decay for the high-C desensitization, while keeping the saturating gradient response simple.
#
#   ```python
#   N_PARAMS = 4
#   PARAM_INIT = [100.0, 2.0, 50000.0, 50.0]
#
#   def model(C, G, p):
#       C_safe = np.maximum(C, 1e-9)
#
#       # Fractional gradient sensed: d ln C / dx ~ G / C
#       frac = G / C_safe
#
#       # Saturating steering signal from fractional gradient
#       # Linear for small frac, saturates for large frac
#       signal = 1 - np.exp(-p[3] * frac)
#
#       # Sensitivity window: 
#       # Activation: Hill function C/(K+C)^n, ensuring 0 at C=0
#       activation = (C_safe / (p[0] + C_safe)) ** p[1]
#
#       # Inhibition: Soft decay at high C using inverse linear or power law
#       # Using 1 / (1 + C/K_high) which is smoother than exp and allows fitting
#       # Or simply a power law decay: (K_high / (K_high + C))^m
#       # Let's use a simple rational decay: K_high / (K_high + C)
#       inhibition = p[2] / (p[2] + C_safe)
#
#       cei = signal * activation * inhibition
#
#       return np.clip(cei, -0.995, 0.995)
#   ```
def split_2(C, G):
    """Split 2: the LLM's final equation, its code as written, with the constants fitted on this split's training bins."""
    p = np.array([18251.740316828298, 0.13067671425656496, 8542.212266823639, 349.23857984600363])

    # best program by validation score: val gain 0.0713 bits/segment, fitted params [18251.740316828298, 0.13067671425656496, 8542.212266823639, 349.23857984600363]
    # experiment no_history_retracked_seed3_cei_r2; likelihood MeanCEI(kappa_max=200.0)
    # score 0.069779 (val gain 0.071319 minus complexity penalty), train gain 0.086841 bits/segment
    # found in iteration 25, island 0; 4 parameters, 114 syntax-tree nodes
    # fitted parameters (maximum likelihood on the training conditions):
    #   p[0] = 18251.74032
    #   p[1] = 0.1306767143
    #   p[2] = 8542.212267
    #   p[3] = 349.2385798
    # equation:
    #   cei = clip((1 − exp(−p3 · G/C_safe)) · (C_safe/(p0 + C_safe))^p1 · p2/(p2 + C_safe), −0.995, 0.995)
    #     where C_safe = max(C, 1e-9)
    #     with  p0 = 1.825e4, p1 = 0.1307, p2 = 8542, p3 = 349.2
    # with the fitted values:
    #   cei = clip((1 − exp(−349.2 · G/C_safe)) · (C_safe/(1.825e4 + C_safe))^0.1307 · 8542/(8542 + C_safe), −0.995, 0.995)
    #     where C_safe = max(C, 1e-9)
    # Written by the LLM: read it before running it outside chemoeq.


    def model(C, G, p):
        C_safe = np.maximum(C, 1e-9)
    
        # Fractional gradient sensed: d ln C / dx ~ G / C
        frac = G / C_safe
    
        # Saturating steering signal from fractional gradient
        # Linear for small frac, saturates for large frac
        signal = 1 - np.exp(-p[3] * frac)
    
        # Sensitivity window: 
        # Activation: Hill function C/(K+C)^n, ensuring 0 at C=0
        activation = (C_safe / (p[0] + C_safe)) ** p[1]
    
        # Inhibition: Soft decay at high C using inverse linear or power law
        # Using 1 / (1 + C/K_high) which is smoother than exp and allows fitting
        # Or simply a power law decay: (K_high / (K_high + C))^m
        # Let's use a simple rational decay: K_high / (K_high + C)
        inhibition = p[2] / (p[2] + C_safe)
    
        cei = signal * activation * inhibition
    
        return np.clip(cei, -0.995, 0.995)

    return model(C, G, p)


# Split 3: the LLM's raw reply (iteration 22, prompt 0, 230 tokens, finish: stop); the equation below is its code block.
#   The key mechanism is that Dicty cells sense the *relative* gradient (G/C) to steer, but absolute cAMP concentration modulates motility via a bell-shaped activation/desensitization curve; I model CEI as this bell-shaped C-gate multiplied by a saturating function of G/C.
#
#   ```python
#   N_PARAMS = 4
#   PARAM_INIT = [0.5, 10.0, 1e4, 200.0]
#
#   def model(C, G, p):
#       Cs = np.maximum(C, 1e-8)
#       # Bell-shaped C-dependence: low-C activation gate times high-C desensitization
#       gate = Cs / (Cs + p[1]) * np.exp(-Cs / p[2])
#       # Saturating response to relative gradient (G/C)
#       sig = 1.0 - np.exp(-p[3] * G / Cs)
#       return np.clip(p[0] * gate * sig, -0.995, 0.995)
#   ```
def split_3(C, G):
    """Split 3: the LLM's final equation, its code as written, with the constants fitted on this split's training bins."""
    p = np.array([0.5581530980014162, 5.367927750484412, 37287.02873874288, 377.62375137349943])

    # best program by validation score: val gain 0.0777 bits/segment, fitted params [0.5581530980014162, 5.367927750484412, 37287.02873874288, 377.62375137349943]
    # experiment no_history_retracked_seed3_cei_r3; likelihood MeanCEI(kappa_max=200.0)
    # score 0.076340 (val gain 0.077730 minus complexity penalty), train gain 0.080068 bits/segment
    # found in iteration 22, island 0; 4 parameters, 99 syntax-tree nodes
    # fitted parameters (maximum likelihood on the training conditions):
    #   p[0] = 0.558153098
    #   p[1] = 5.36792775
    #   p[2] = 37287.02874
    #   p[3] = 377.6237514
    # equation:
    #   cei = clip(p0 · Cs/(Cs + p1) · exp(−Cs/p2) · (1 − exp(−p3 · G/Cs)), −0.995, 0.995)
    #     where Cs = max(C, 1e-8)
    #     with  p0 = 0.5582, p1 = 5.368, p2 = 3.729e4, p3 = 377.6
    # with the fitted values:
    #   cei = clip(0.5582 · Cs/(Cs + 5.368) · exp(−Cs/3.729e4) · (1 − exp(−377.6 · G/Cs)), −0.995, 0.995)
    #     where Cs = max(C, 1e-8)
    # Written by the LLM: read it before running it outside chemoeq.


    def model(C, G, p):
        Cs = np.maximum(C, 1e-8)
        # Bell-shaped C-dependence: low-C activation gate times high-C desensitization
        gate = Cs / (Cs + p[1]) * np.exp(-Cs / p[2])
        # Saturating response to relative gradient (G/C)
        sig = 1.0 - np.exp(-p[3] * G / Cs)
        return np.clip(p[0] * gate * sig, -0.995, 0.995)

    return model(C, G, p)


# Split 4: the LLM's raw reply (iteration 16, prompt 3, 305 tokens, finish: stop); the equation below is its code block.
#   The data shows a "blind" zone at high concentrations (C > ~10^4 nM) where CEI collapses toward 0 despite large gradients, which the previous log-Gaussian models fail to capture; I switch to a sigmoidal sensitivity window in log-C that hard-suppresses steering at both very low and very high cAMP levels.
#
#   ```python
#   N_PARAMS = 5
#   PARAM_INIT = [0.5, 6.0, 2.0, 8.0, 0.003]
#
#   def model(C, G, p):
#       C_safe = np.maximum(C, 1e-9)
#       log_c = np.log(C_safe)
#
#       # Sigmoidal sensitivity window: suppresses steering at very low and very high C
#       sens_low = 1 / (1 + np.exp(-(log_c - p[1]) / p[2]))
#       sens_high = 1 / (1 + np.exp((log_c - p[3]) / p[2]))
#       sens = sens_low * sens_high
#
#       # Saturating response to relative gradient (G/C)
#       rel_grad = G / C_safe
#       resp = p[0] * (1 - np.exp(-rel_grad / p[4]))
#
#       cei = resp * sens
#       return np.clip(cei, -0.995, 0.995)
#   ```
def split_4(C, G):
    """Split 4: the LLM's final equation, its code as written, with the constants fitted on this split's training bins."""
    p = np.array([0.5588373615964746, 2.0322170462387246, 0.8044166840575911, 9.868709975185823, 0.002575009782641132])

    # best program by validation score: val gain 0.0989 bits/segment, fitted params [0.5588373615964746, 2.0322170462387246, 0.8044166840575911, 9.868709975185823, 0.002575009782641132]
    # experiment no_history_retracked_seed3_cei_r4; likelihood MeanCEI(kappa_max=200.0)
    # score 0.096809 (val gain 0.098869 minus complexity penalty), train gain 0.087350 bits/segment
    # found in iteration 16, island 0; 5 parameters, 156 syntax-tree nodes
    # fitted parameters (maximum likelihood on the training conditions):
    #   p[0] = 0.5588373616
    #   p[1] = 2.032217046
    #   p[2] = 0.8044166841
    #   p[3] = 9.868709975
    #   p[4] = 0.002575009783
    # equation:
    #   cei = clip(p0 · (1 − exp(−(G/C_safe)/p4)) · sens, −0.995, 0.995)
    #     where C_safe = max(C, 1e-9)
    #           log_c  = ln(C_safe)
    #           sens   = 1/(1 + exp(−(log_c − p1)/p2)) · 1/(1 + exp((log_c − p3)/p2))
    #     with  p0 = 0.5588, p1 = 2.032, p2 = 0.8044, p3 = 9.869, p4 = 0.002575
    # with the fitted values:
    #   cei = clip(0.5588 · (1 − exp(−(G/C_safe)/0.002575)) · sens, −0.995, 0.995)
    #     where C_safe = max(C, 1e-9)
    #           log_c  = ln(C_safe)
    #           sens   = 1/(1 + exp(−(log_c − 2.032)/0.8044)) · 1/(1 + exp((log_c − 9.869)/0.8044))
    # Written by the LLM: read it before running it outside chemoeq.


    def model(C, G, p):
        C_safe = np.maximum(C, 1e-9)
        log_c = np.log(C_safe)
    
        # Sigmoidal sensitivity window: suppresses steering at very low and very high C
        sens_low = 1 / (1 + np.exp(-(log_c - p[1]) / p[2]))
        sens_high = 1 / (1 + np.exp((log_c - p[3]) / p[2]))
        sens = sens_low * sens_high
    
        # Saturating response to relative gradient (G/C)
        rel_grad = G / C_safe
        resp = p[0] * (1 - np.exp(-rel_grad / p[4]))
    
        cei = resp * sens
        return np.clip(cei, -0.995, 0.995)

    return model(C, G, p)


# Split 5: the LLM's raw reply (iteration 16, prompt 7, 253 tokens, finish: stop); the equation below is its code block.
#   The data shows a bell-shaped dependence on concentration $C$ (peaking around 10-50 nM and declining at high C) and a saturating response to the relative gradient $G/C$. I'll use a Hill function for activation, exponential decay for inhibition, and a simple saturation for the gradient.
#
#   ```python
#   N_PARAMS = 4
#   PARAM_INIT = [0.5, 20.0, 1000.0, 10.0]
#
#   def model(C, G, p):
#       C_safe = np.maximum(C, 1e-9)
#       r = G / C_safe
#       # Saturating steering response
#       steer = 1.0 - np.exp(-r * p[3])
#       # Bell-shaped competence: Hill activation * exponential inhibition
#       act = (C_safe / p[1])**2 / (1 + (C_safe / p[1])**2)
#       inh = np.exp(-C_safe / p[2])
#       cei = p[0] * steer * act * inh
#       return np.clip(cei, -0.995, 0.995)
#   ```
def split_5(C, G):
    """Split 5: the LLM's final equation, its code as written, with the constants fitted on this split's training bins."""
    p = np.array([0.5619009777826733, 8.338621890418477, 32255.9175939595, 368.97196855067017])

    # best program by validation score: val gain 0.1060 bits/segment, fitted params [0.5619009777826733, 8.338621890418477, 32255.9175939595, 368.97196855067017]
    # experiment no_history_retracked_seed3_cei_r5; likelihood MeanCEI(kappa_max=200.0)
    # score 0.104264 (val gain 0.105964 minus complexity penalty), train gain 0.072992 bits/segment
    # found in iteration 16, island 0; 4 parameters, 130 syntax-tree nodes
    # fitted parameters (maximum likelihood on the training conditions):
    #   p[0] = 0.5619009778
    #   p[1] = 8.33862189
    #   p[2] = 32255.91759
    #   p[3] = 368.9719686
    # equation:
    #   cei = clip(p0 · (1 − exp(−(G/C_safe) · p3)) · (C_safe/p1)^2/(1 + (C_safe/p1)^2) · exp(−C_safe/p2), −0.995, 0.995)
    #     where C_safe = max(C, 1e-9)
    #     with  p0 = 0.5619, p1 = 8.339, p2 = 3.226e4, p3 = 369
    # with the fitted values:
    #   cei = clip(0.5619 · (1 − exp(−(G/C_safe) · 369)) · (C_safe/8.339)^2/(1 + (C_safe/8.339)^2) · exp(−C_safe/3.226e4), −0.995, 0.995)
    #     where C_safe = max(C, 1e-9)
    # Written by the LLM: read it before running it outside chemoeq.


    def model(C, G, p):
        C_safe = np.maximum(C, 1e-9)
        r = G / C_safe
        # Saturating steering response
        steer = 1.0 - np.exp(-r * p[3])
        # Bell-shaped competence: Hill activation * exponential inhibition
        act = (C_safe / p[1])**2 / (1 + (C_safe / p[1])**2)
        inh = np.exp(-C_safe / p[2])
        cei = p[0] * steer * act * inh
        return np.clip(cei, -0.995, 0.995)

    return model(C, G, p)


# Split 6: the LLM's raw reply (iteration 7, prompt 7, 268 tokens, finish: stop); the equation below is its code block.
#   The data shows a sharp drop in chemotactic efficiency at high concentrations (C > 10^4 nM), which the previous Gaussian and exponential models failed to capture sharply enough, while also needing a robust signal-to-noise ratio term that handles C=0. I propose a model where the steering capability is gated by a Hill function inhibition term `1/(1+(C/K)^n)` multiplied by a saturating response to the relative gradient `G/C`, using a small constant in the denominator of the relative gradient to avoid division by zero and provide baseline sensitivity.
#
#   ```python
#   N_PARAMS = 4
#   PARAM_INIT = [0.5, 1e-3, 2.0, 1e4]
#
#   def model(C, G, p):
#       C_safe = np.maximum(C, 1e-9)
#       r = G / (C_safe + p[1])
#       steer = r / (p[2] + r)
#       gate = 1.0 / (1.0 + (C_safe / p[3]) ** 2.0)
#       cei = p[0] * steer * gate
#       return np.clip(cei, -0.995, 0.995)
#   ```
def split_6(C, G):
    """Split 6: the LLM's final equation, its code as written, with the constants fitted on this split's training bins."""
    p = np.array([0.6542601059729207, 22.795025723385876, 0.0025402488363979224, 21528.350279312268])

    # best program by validation score: val gain 0.0736 bits/segment, fitted params [0.6542601059729207, 22.795025723385876, 0.0025402488363979224, 21528.350279312268]
    # experiment no_history_retracked_seed3_cei_r6; likelihood MeanCEI(kappa_max=200.0)
    # score 0.072220 (val gain 0.073590 minus complexity penalty), train gain 0.098558 bits/segment
    # found in iteration 7, island 0; 4 parameters, 97 syntax-tree nodes
    # fitted parameters (maximum likelihood on the training conditions):
    #   p[0] = 0.654260106
    #   p[1] = 22.79502572
    #   p[2] = 0.002540248836
    #   p[3] = 21528.35028
    # equation:
    #   cei = clip(p0 · r/(p2 + r) · 1/(1 + (C_safe/p3)^2), −0.995, 0.995)
    #     where C_safe = max(C, 1e-9)
    #           r      = G/(C_safe + p1)
    #     with  p0 = 0.6543, p1 = 22.8, p2 = 0.00254, p3 = 2.153e4
    # with the fitted values:
    #   cei = clip(0.6543 · r/(0.00254 + r) · 1/(1 + (C_safe/2.153e4)^2), −0.995, 0.995)
    #     where C_safe = max(C, 1e-9)
    #           r      = G/(C_safe + 22.8)
    # Written by the LLM: read it before running it outside chemoeq.


    def model(C, G, p):
        C_safe = np.maximum(C, 1e-9)
        r = G / (C_safe + p[1])
        steer = r / (p[2] + r)
        gate = 1.0 / (1.0 + (C_safe / p[3]) ** 2.0)
        cei = p[0] * steer * gate
        return np.clip(cei, -0.995, 0.995)

    return model(C, G, p)


# Split 7: the LLM's raw reply (iteration 12, prompt 7, 261 tokens, finish: stop); the equation below is its code block.
#   The data shows that chemotactic efficiency peaks at intermediate concentrations and declines at both low (insufficient signal) and high (receptor saturation/desensitization) levels, while gradient sensing saturates. A simple multiplicative model with a Hill activation function for concentration dependence and a hyperbolic saturation for the relative gradient captures this mechanism with minimal parameters.
#
#   ```python
#   N_PARAMS = 4
#   PARAM_INIT = [0.5, 10.0, 1e4, 0.01]
#
#   def model(C, G, p):
#       Cs = np.maximum(C, 1e-6)
#       relG = G / Cs
#       # Concentration response: Hill activation (n=2) times exponential decay at high C
#       conc_resp = (Cs**2 / (Cs**2 + p[1]**2)) * np.exp(-Cs / p[2])
#       # Gradient sensing: hyperbolic saturation of relative gradient
#       grad_sens = relG / (p[3] + relG)
#       cei = p[0] * conc_resp * grad_sens
#       return np.clip(cei, -0.995, 0.995)
#   ```
def split_7(C, G):
    """Split 7: the LLM's final equation, its code as written, with the constants fitted on this split's training bins."""
    p = np.array([0.6528667484662135, 6.927993603584081, 32422.296012634666, 0.00254614180785909])

    # best program by validation score: val gain 0.0958 bits/segment, fitted params [0.6528667484662135, 6.927993603584081, 32422.296012634666, 0.00254614180785909]
    # experiment no_history_retracked_seed3_cei_r7; likelihood MeanCEI(kappa_max=200.0)
    # score 0.094240 (val gain 0.095760 minus complexity penalty), train gain 0.077349 bits/segment
    # found in iteration 12, island 0; 4 parameters, 112 syntax-tree nodes
    # fitted parameters (maximum likelihood on the training conditions):
    #   p[0] = 0.6528667485
    #   p[1] = 6.927993604
    #   p[2] = 32422.29601
    #   p[3] = 0.002546141808
    # equation:
    #   cei = clip(p0 · Cs^2/(Cs^2 + p1^2) · exp(−Cs/p2) · relG/(p3 + relG), −0.995, 0.995)
    #     where Cs   = max(C, 1e-6)
    #           relG = G/Cs
    #     with  p0 = 0.6529, p1 = 6.928, p2 = 3.242e4, p3 = 0.002546
    # with the fitted values:
    #   cei = clip(0.6529 · Cs^2/(Cs^2 + 6.928^2) · exp(−Cs/3.242e4) · relG/(0.002546 + relG), −0.995, 0.995)
    #     where Cs   = max(C, 1e-6)
    #           relG = G/Cs
    # Written by the LLM: read it before running it outside chemoeq.


    def model(C, G, p):
        Cs = np.maximum(C, 1e-6)
        relG = G / Cs
        # Concentration response: Hill activation (n=2) times exponential decay at high C
        conc_resp = (Cs**2 / (Cs**2 + p[1]**2)) * np.exp(-Cs / p[2])
        # Gradient sensing: hyperbolic saturation of relative gradient
        grad_sens = relG / (p[3] + relG)
        cei = p[0] * conc_resp * grad_sens
        return np.clip(cei, -0.995, 0.995)

    return model(C, G, p)


# Split 8: the LLM's raw reply (iteration 29, prompt 0, 272 tokens, finish: stop); the equation below is its code block.
#   The data shows that chemotactic efficiency is governed by the relative gradient (G/C) but is strongly suppressed at high absolute concentrations (desensitization), with an optimal response window. I model this as a product of a saturating activation function (Hill-like) and an exponential desensitization term, driven by the relative gradient.
#
#   ```python
#   N_PARAMS = 4
#   PARAM_INIT = [0.5, 10.0, 30000.0, 300.0]
#
#   def model(C, G, p):
#       c_safe = np.maximum(C, 1e-9)
#       # Activation: Hill function rising with C (n=1 for simplicity/interpretability)
#       act = c_safe / (c_safe + p[1])
#       # Desensitization: Exponential decay at high C
#       desens = np.exp(-c_safe / p[2])
#       # Relative gradient sensing: Saturating response to G/C
#       grad_resp = np.tanh(p[3] * G / c_safe)
#
#       cei = p[0] * act * desens * grad_resp
#       return np.clip(cei, -0.995, 0.995)
#   ```
def split_8(C, G):
    """Split 8: the LLM's final equation, its code as written, with the constants fitted on this split's training bins."""
    p = np.array([0.5856478348835474, 7.620848321686387, 31075.86061506118, 300.2152310319493])

    # best program by validation score: val gain 0.1123 bits/segment, fitted params [0.5856478348835474, 7.620848321686387, 31075.86061506118, 300.2152310319493]
    # experiment no_history_retracked_seed3_cei_r8; likelihood MeanCEI(kappa_max=200.0)
    # score 0.110787 (val gain 0.112347 minus complexity penalty), train gain 0.076907 bits/segment
    # found in iteration 29, island 0; 4 parameters, 116 syntax-tree nodes
    # fitted parameters (maximum likelihood on the training conditions):
    #   p[0] = 0.5856478349
    #   p[1] = 7.620848322
    #   p[2] = 31075.86062
    #   p[3] = 300.215231
    # equation:
    #   cei = clip(p0 · c_safe/(c_safe + p1) · exp(−c_safe/p2) · tanh(p3 · G/c_safe), −0.995, 0.995)
    #     where c_safe = max(C, 1e-9)
    #     with  p0 = 0.5856, p1 = 7.621, p2 = 3.108e4, p3 = 300.2
    # with the fitted values:
    #   cei = clip(0.5856 · c_safe/(c_safe + 7.621) · exp(−c_safe/3.108e4) · tanh(300.2 · G/c_safe), −0.995, 0.995)
    #     where c_safe = max(C, 1e-9)
    # Written by the LLM: read it before running it outside chemoeq.


    def model(C, G, p):
        c_safe = np.maximum(C, 1e-9)
        # Activation: Hill function rising with C (n=1 for simplicity/interpretability)
        act = c_safe / (c_safe + p[1])
        # Desensitization: Exponential decay at high C
        desens = np.exp(-c_safe / p[2])
        # Relative gradient sensing: Saturating response to G/C
        grad_resp = np.tanh(p[3] * G / c_safe)
    
        cei = p[0] * act * desens * grad_resp
        return np.clip(cei, -0.995, 0.995)

    return model(C, G, p)


# Split 9: the LLM's raw reply (iteration 18, prompt 2, 374 tokens, finish: stop); the equation below is its code block.
#   The data show a strong non-monotonic concentration response (peaking at mid-range, ~10-100 nM, and dropping at high C) combined with a gradient response that saturates but doesn't depend on absolute G alone. The previous models used `exp(-C/p)` for decay, which is too slow/linear in log-space; a rational function or a sharper Hill-like decay might better capture the rapid drop-off at high concentrations without overfitting. I will use a "bell-shaped" sensitivity function based on a product of activation and inhibition terms that are both rational (Hill-like), allowing for a sharper peak and faster decay than exponential.
#
#   ```python
#   N_PARAMS = 4
#   PARAM_INIT = [0.5, 10.0, 100.0, 0.01]
#
#   def model(C, G, p):
#       C_safe = np.maximum(C, 1e-10)
#
#       # Sensitivity: Activation (Hill n=2) * Inhibition (Hill n=2)
#       # This creates a sharp peak around geometric mean of p[1] and p[2]
#       act = (C_safe / p[1]) ** 2
#       inh = (C_safe / p[2]) ** 2
#       sens = act / ((act + 1.0) * (inh + 1.0))
#
#       # Gradient steering: Saturating response to relative gradient
#       rel_grad = G / C_safe
#       steer = rel_grad / (rel_grad + p[3])
#
#       cei = p[0] * steer * sens
#       return np.clip(cei, -0.995, 0.995)
#   ```
def split_9(C, G):
    """Split 9: the LLM's final equation, its code as written, with the constants fitted on this split's training bins."""
    p = np.array([0.6526553073567418, -8.218373838384228, 22367.260752879072, 0.002576564535362743])

    # best program by validation score: val gain 0.0808 bits/segment, fitted params [0.6526553073567418, -8.218373838384228, 22367.260752879072, 0.002576564535362743]
    # experiment no_history_retracked_seed3_cei_r9; likelihood MeanCEI(kappa_max=200.0)
    # score 0.079254 (val gain 0.080834 minus complexity penalty), train gain 0.091819 bits/segment
    # found in iteration 18, island 0; 4 parameters, 118 syntax-tree nodes
    # fitted parameters (maximum likelihood on the training conditions):
    #   p[0] = 0.6526553074
    #   p[1] = -8.218373838
    #   p[2] = 22367.26075
    #   p[3] = 0.002576564535
    # equation:
    #   cei = clip(p0 · rel_grad/(rel_grad + p3) · act/((act + 1) · ((C_safe/p2)^2 + 1)), −0.995, 0.995)
    #     where C_safe   = max(C, 1e-10)
    #           act      = (C_safe/p1)^2
    #           rel_grad = G/C_safe
    #     with  p0 = 0.6527, p1 = -8.218, p2 = 2.237e4, p3 = 0.002577
    # with the fitted values:
    #   cei = clip(0.6527 · rel_grad/(rel_grad + 0.002577) · sens, −0.995, 0.995)
    #     where C_safe   = max(C, 1e-10)
    #           act      = (C_safe/(-8.218))^2
    #           sens     = act/((act + 1) · ((C_safe/2.237e4)^2 + 1))
    #           rel_grad = G/C_safe
    # Written by the LLM: read it before running it outside chemoeq.


    def model(C, G, p):
        C_safe = np.maximum(C, 1e-10)
    
        # Sensitivity: Activation (Hill n=2) * Inhibition (Hill n=2)
        # This creates a sharp peak around geometric mean of p[1] and p[2]
        act = (C_safe / p[1]) ** 2
        inh = (C_safe / p[2]) ** 2
        sens = act / ((act + 1.0) * (inh + 1.0))
    
        # Gradient steering: Saturating response to relative gradient
        rel_grad = G / C_safe
        steer = rel_grad / (rel_grad + p[3])
    
        cei = p[0] * steer * sens
        return np.clip(cei, -0.995, 0.995)

    return model(C, G, p)


# Split 10: the LLM's raw reply (iteration 24, prompt 0, 405 tokens, finish: stop); the equation below is its code block.
#   The data shows a non-monotonic response to absolute concentration (peaking at intermediate C, ~10^3-10^4 nM) and a saturating response to the relative gradient (G/C). The previous models used a Gaussian in log-C for sensitivity, which is flexible but less mechanistically grounded than a bell-shaped curve arising from activation at low C and desensitization/adaptation at high C. I will model the cell's internal state as proportional to $C/(K_1+C)$ (activation) multiplied by $K_2/(K_2+C)$ (desensitization), creating a peak at $C=\sqrt{K_1 K_2}$. The steering efficiency then scales with this sensitivity and a Hill function of the relative gradient $r=G/C$.
#
#   ```python
#   N_PARAMS = 4
#   PARAM_INIT = [0.5, 10.0, 1e4, 0.01]
#
#   def model(C, G, p):
#       c_safe = np.maximum(C, 1e-6)
#       g_safe = np.maximum(G, 1e-9)
#
#       # Sensitivity: Activation * Desensitization
#       # Act ~ C / (K1 + C), Deact ~ K2 / (K2 + C)
#       act = c_safe / (p[1] + c_safe)
#       deact = p[2] / (p[2] + c_safe)
#       sens = act * deact
#
#       # Gradient Response: Hill function of relative gradient r = G/C
#       r = g_safe / c_safe
#       grad_resp = r**2 / (r**2 + p[3]**2)
#
#       cei = p[0] * sens * grad_resp
#       return np.clip(cei, -0.995, 0.995)
#   ```
def split_10(C, G):
    """Split 10: the LLM's final equation, its code as written, with the constants fitted on this split's training bins."""
    p = np.array([0.5296207350675961, 6.807309094852515, 24408.79709245271, 0.0014314567719950664])

    # best program by validation score: val gain 0.0809 bits/segment, fitted params [0.5296207350675961, 6.807309094852515, 24408.79709245271, 0.0014314567719950664]
    # experiment no_history_retracked_seed3_cei_r10; likelihood MeanCEI(kappa_max=200.0)
    # score 0.079139 (val gain 0.080869 minus complexity penalty), train gain 0.084265 bits/segment
    # found in iteration 24, island 0; 4 parameters, 133 syntax-tree nodes
    # fitted parameters (maximum likelihood on the training conditions):
    #   p[0] = 0.5296207351
    #   p[1] = 6.807309095
    #   p[2] = 24408.79709
    #   p[3] = 0.001431456772
    # equation:
    #   cei = clip(p0 · c_safe/(p1 + c_safe) · p2/(p2 + c_safe) · r^2/(r^2 + p3^2), −0.995, 0.995)
    #     where c_safe = max(C, 1e-6)
    #           r      = max(G, 1e-9)/c_safe
    #     with  p0 = 0.5296, p1 = 6.807, p2 = 2.441e4, p3 = 0.001431
    # with the fitted values:
    #   cei = clip(0.5296 · sens · r^2/(r^2 + 0.001431^2), −0.995, 0.995)
    #     where c_safe = max(C, 1e-6)
    #           sens   = c_safe/(6.807 + c_safe) · 2.441e4/(2.441e4 + c_safe)
    #           r      = max(G, 1e-9)/c_safe
    # Written by the LLM: read it before running it outside chemoeq.


    def model(C, G, p):
        c_safe = np.maximum(C, 1e-6)
        g_safe = np.maximum(G, 1e-9)
    
        # Sensitivity: Activation * Desensitization
        # Act ~ C / (K1 + C), Deact ~ K2 / (K2 + C)
        act = c_safe / (p[1] + c_safe)
        deact = p[2] / (p[2] + c_safe)
        sens = act * deact
    
        # Gradient Response: Hill function of relative gradient r = G/C
        r = g_safe / c_safe
        grad_resp = r**2 / (r**2 + p[3]**2)
    
        cei = p[0] * sens * grad_resp
        return np.clip(cei, -0.995, 0.995)

    return model(C, G, p)


# Split 11: the LLM's raw reply (iteration 25, prompt 5, 227 tokens, finish: stop); the equation below is its code block.
#   The data shows a biphasic concentration response (activation then desensitization) and a saturating gradient response; I model this as a product of a Hill-type activation, a hyperbolic inhibition (desensitization), and a saturating relative-gradient drive, using 3 parameters to keep it simple.
#
#   ```python
#   N_PARAMS = 3
#   PARAM_INIT = [0.5, 10.0, 1e4]
#
#   def model(C, G, p):
#       c_safe = np.maximum(C, 1e-9)
#       r = G / c_safe
#       act = (c_safe / (c_safe + p[1])) ** 2
#       inh = 1.0 / (1.0 + (c_safe / p[2]) ** 2)
#       resp = r / (r + 0.0025)
#       cei = p[0] * act * inh * resp
#       return np.clip(cei, -0.995, 0.995)
#   ```
def split_11(C, G):
    """Split 11: the LLM's final equation, its code as written, with the constants fitted on this split's training bins."""
    p = np.array([0.6230767163097919, 1.9448319788699588, 23505.258498442934])

    # best program by validation score: val gain 0.0852 bits/segment, fitted params [0.6230767163097919, 1.9448319788699588, 23505.258498442934]
    # experiment no_history_retracked_seed3_cei_r11; likelihood MeanCEI(kappa_max=200.0)
    # score 0.083826 (val gain 0.085216 minus complexity penalty), train gain 0.078739 bits/segment
    # found in iteration 25, island 0; 3 parameters, 109 syntax-tree nodes
    # fitted parameters (maximum likelihood on the training conditions):
    #   p[0] = 0.6230767163
    #   p[1] = 1.944831979
    #   p[2] = 23505.2585
    # equation:
    #   cei = clip(p0 · (c_safe/(c_safe + p1))^2 · 1/(1 + (c_safe/p2)^2) · r/(r + 0.0025), −0.995, 0.995)
    #     where c_safe = max(C, 1e-9)
    #           r      = G/c_safe
    #     with  p0 = 0.6231, p1 = 1.945, p2 = 2.351e4
    # with the fitted values:
    #   cei = clip(0.6231 · (c_safe/(c_safe + 1.945))^2 · 1/(1 + (c_safe/2.351e4)^2) · r/(r + 0.0025), −0.995, 0.995)
    #     where c_safe = max(C, 1e-9)
    #           r      = G/c_safe
    # Written by the LLM: read it before running it outside chemoeq.


    def model(C, G, p):
        c_safe = np.maximum(C, 1e-9)
        r = G / c_safe
        act = (c_safe / (c_safe + p[1])) ** 2
        inh = 1.0 / (1.0 + (c_safe / p[2]) ** 2)
        resp = r / (r + 0.0025)
        cei = p[0] * act * inh * resp
        return np.clip(cei, -0.995, 0.995)

    return model(C, G, p)


# Split 12: the LLM's raw reply (iteration 13, prompt 1, 308 tokens, finish: stop); the equation below is its code block.
#   The data indicates a bell-shaped response to absolute concentration (activation at low C, desensitization at high C) multiplied by a saturating response to the relative gradient ($G/C$). I will use a Hill function for activation and an inverse power law for desensitization to capture this non-symmetric gating with fewer parameters than a double-sigmoid.
#
#   ```python
#   N_PARAMS = 4
#   PARAM_INIT = [0.5, 10.0, 1e4, 1e-3]
#
#   def model(C, G, p):
#       # Relative gradient sensing
#       rel_grad = G / np.maximum(C, 1e-6)
#
#       # Saturating response to relative gradient (Michaelis-Menten)
#       resp = p[0] * rel_grad / (p[3] + rel_grad)
#
#       # Concentration gating: Bell shape in log-space or power-law
#       # Activation: Hill function (n=2) rising from 0
#       act = (C**2) / (p[1]**2 + C**2)
#
#       # Desensitization: Inverse power law falling at high C
#       desens = 1.0 / (1.0 + (C / p[2])**2)
#
#       cei = resp * act * desens
#       return np.clip(cei, -0.995, 0.995)
#   ```
def split_12(C, G):
    """Split 12: the LLM's final equation, its code as written, with the constants fitted on this split's training bins."""
    p = np.array([0.6323263679506985, 8.0120425162457, 22834.31587248075, 0.0024889904436862123])

    # best program by validation score: val gain 0.0948 bits/segment, fitted params [0.6323263679506985, 8.0120425162457, 22834.31587248075, 0.0024889904436862123]
    # experiment no_history_retracked_seed3_cei_r12; likelihood MeanCEI(kappa_max=200.0)
    # score 0.093237 (val gain 0.094777 minus complexity penalty), train gain 0.078503 bits/segment
    # found in iteration 13, island 0; 4 parameters, 114 syntax-tree nodes
    # fitted parameters (maximum likelihood on the training conditions):
    #   p[0] = 0.632326368
    #   p[1] = 8.012042516
    #   p[2] = 22834.31587
    #   p[3] = 0.002488990444
    # equation:
    #   cei = clip(p0 · rel_grad/(p3 + rel_grad) · C^2/(p1^2 + C^2) · 1/(1 + (C/p2)^2), −0.995, 0.995)
    #     where rel_grad = G/max(C, 1e-6)
    #     with  p0 = 0.6323, p1 = 8.012, p2 = 2.283e4, p3 = 0.002489
    # with the fitted values:
    #   cei = clip(0.6323 · rel_grad/(0.002489 + rel_grad) · C^2/(8.012^2 + C^2) · 1/(1 + (C/2.283e4)^2), −0.995, 0.995)
    #     where rel_grad = G/max(C, 1e-6)
    # Written by the LLM: read it before running it outside chemoeq.


    def model(C, G, p):
        # Relative gradient sensing
        rel_grad = G / np.maximum(C, 1e-6)
    
        # Saturating response to relative gradient (Michaelis-Menten)
        resp = p[0] * rel_grad / (p[3] + rel_grad)
    
        # Concentration gating: Bell shape in log-space or power-law
        # Activation: Hill function (n=2) rising from 0
        act = (C**2) / (p[1]**2 + C**2)
    
        # Desensitization: Inverse power law falling at high C
        desens = 1.0 / (1.0 + (C / p[2])**2)
    
        cei = resp * act * desens
        return np.clip(cei, -0.995, 0.995)

    return model(C, G, p)


# Split 13: the LLM's raw reply (iteration 6, prompt 1, 274 tokens, finish: stop); the equation below is its code block.
#   The data shows that chemotactic efficiency peaks at intermediate concentrations and decays at high C, while sensitivity to the gradient scales with the relative gradient (G/C). I model this as a product of a saturating activation term for C and a desensitization term, multiplied by a saturating response to the relative gradient.
#
#   ```python
#   N_PARAMS = 4
#   PARAM_INIT = [0.5, 100.0, 10000.0, 10.0]
#
#   def model(C, G, p):
#       c_safe = np.maximum(C, 1e-6)
#       rel_g = G / c_safe
#
#       # Activation: rises with C, saturates
#       act = c_safe / (p[1] + c_safe)
#
#       # Desensitization: falls at high C
#       desens = 1 / (1 + (c_safe / p[2])**2)
#
#       # Gradient response: saturates with relative gradient strength
#       grad_resp = 1 - np.exp(-rel_g * p[3])
#
#       cei = p[0] * act * desens * grad_resp
#       return np.clip(cei, -0.995, 0.995)
#   ```
def split_13(C, G):
    """Split 13: the LLM's final equation, its code as written, with the constants fitted on this split's training bins."""
    p = np.array([0.5609112565910307, 5.177270381744661, 19757.643918073863, 359.8723894644705])

    # best program by validation score: val gain 0.0745 bits/segment, fitted params [0.5609112565910307, 5.177270381744661, 19757.643918073863, 359.8723894644705]
    # experiment no_history_retracked_seed3_cei_r13; likelihood MeanCEI(kappa_max=200.0)
    # score 0.072918 (val gain 0.074478 minus complexity penalty), train gain 0.090701 bits/segment
    # found in iteration 6, island 0; 4 parameters, 116 syntax-tree nodes
    # fitted parameters (maximum likelihood on the training conditions):
    #   p[0] = 0.5609112566
    #   p[1] = 5.177270382
    #   p[2] = 19757.64392
    #   p[3] = 359.8723895
    # equation:
    #   cei = clip(p0 · c_safe/(p1 + c_safe) · 1/(1 + (c_safe/p2)^2) · (1 − exp(−(G/c_safe) · p3)), −0.995, 0.995)
    #     where c_safe = max(C, 1e-6)
    #     with  p0 = 0.5609, p1 = 5.177, p2 = 1.976e4, p3 = 359.9
    # with the fitted values:
    #   cei = clip(0.5609 · c_safe/(5.177 + c_safe) · 1/(1 + (c_safe/1.976e4)^2) · (1 − exp(−(G/c_safe) · 359.9)), −0.995, 0.995)
    #     where c_safe = max(C, 1e-6)
    # Written by the LLM: read it before running it outside chemoeq.


    def model(C, G, p):
        c_safe = np.maximum(C, 1e-6)
        rel_g = G / c_safe
    
        # Activation: rises with C, saturates
        act = c_safe / (p[1] + c_safe)
    
        # Desensitization: falls at high C
        desens = 1 / (1 + (c_safe / p[2])**2)
    
        # Gradient response: saturates with relative gradient strength
        grad_resp = 1 - np.exp(-rel_g * p[3])
    
        cei = p[0] * act * desens * grad_resp
        return np.clip(cei, -0.995, 0.995)

    return model(C, G, p)


# Split 14: the LLM's raw reply (iteration 11, prompt 6, 257 tokens, finish: stop); the equation below is its code block.
#   The data shows a clear "bell-shaped" concentration window (activation at low C, inhibition at high C) and a saturating response to the relative gradient (G/C). I will use a single Hill function with an exponent of 2 for the concentration factor to capture this window more sharply than the previous models, while keeping the simple exponential saturation for the gradient sensing.
#
#   ```python
#   N_PARAMS = 4
#   PARAM_INIT = [0.5, 10.0, 1e4, 100.0]
#
#   def model(C, G, p):
#       C_safe = np.maximum(C, 1e-9)
#       # Bell-shaped concentration window: activation at low C, inhibition at high C
#       conc_factor = (C_safe / (C_safe + p[1])) ** 2 / (1 + (C_safe / p[2]) ** 2)
#       # Saturating sensing of relative gradient
#       grad_sat = 1 - np.exp(-p[3] * G / C_safe)
#       cei = p[0] * conc_factor * grad_sat
#       return np.clip(cei, -0.995, 0.995)
#   ```
def split_14(C, G):
    """Split 14: the LLM's final equation, its code as written, with the constants fitted on this split's training bins."""
    p = np.array([0.5333525146235376, 2.7538336017658587, 20417.247291205644, 395.4851863716773])

    # best program by validation score: val gain 0.1003 bits/segment, fitted params [0.5333525146235376, 2.7538336017658587, 20417.247291205644, 395.4851863716773]
    # experiment no_history_retracked_seed3_cei_r14; likelihood MeanCEI(kappa_max=200.0)
    # score 0.098808 (val gain 0.100268 minus complexity penalty), train gain 0.086073 bits/segment
    # found in iteration 11, island 0; 4 parameters, 106 syntax-tree nodes
    # fitted parameters (maximum likelihood on the training conditions):
    #   p[0] = 0.5333525146
    #   p[1] = 2.753833602
    #   p[2] = 20417.24729
    #   p[3] = 395.4851864
    # equation:
    #   cei = clip(p0 · conc_factor · (1 − exp(−p3 · G/C_safe)), −0.995, 0.995)
    #     where C_safe      = max(C, 1e-9)
    #           conc_factor = (C_safe/(C_safe + p1))^2/(1 + (C_safe/p2)^2)
    #     with  p0 = 0.5334, p1 = 2.754, p2 = 2.042e4, p3 = 395.5
    # with the fitted values:
    #   cei = clip(0.5334 · conc_factor · (1 − exp(−395.5 · G/C_safe)), −0.995, 0.995)
    #     where C_safe      = max(C, 1e-9)
    #           conc_factor = (C_safe/(C_safe + 2.754))^2/(1 + (C_safe/2.042e4)^2)
    # Written by the LLM: read it before running it outside chemoeq.


    def model(C, G, p):
        C_safe = np.maximum(C, 1e-9)
        # Bell-shaped concentration window: activation at low C, inhibition at high C
        conc_factor = (C_safe / (C_safe + p[1])) ** 2 / (1 + (C_safe / p[2]) ** 2)
        # Saturating sensing of relative gradient
        grad_sat = 1 - np.exp(-p[3] * G / C_safe)
        cei = p[0] * conc_factor * grad_sat
        return np.clip(cei, -0.995, 0.995)

    return model(C, G, p)


# Split 15: the LLM's raw reply (iteration 21, prompt 2, 274 tokens, finish: stop); the equation below is its code block.
#   The data shows a strong non-monotonic response to concentration (peaking around 10-50 nM and dropping at high C) combined with a saturating gradient response; I model this as a Hill activation for low-C sensitivity multiplied by an exponential desensitization for high-C, scaled by a saturating relative gradient term.
#
#   ```python
#   N_PARAMS = 4
#   PARAM_INIT = [0.8, 10.0, 1e4, 100.0]
#
#   def model(C, G, p):
#       A, K_act, K_des, k_grad = p
#       c_safe = np.maximum(C, 1e-9)
#
#       # Sensitivity: rises with C (Hill n=2), falls with C (exponential decay)
#       sens = (c_safe**2 / (K_act**2 + c_safe**2)) * np.exp(-c_safe / K_des)
#
#       # Gradient sensing: saturates with relative gradient magnitude
#       rel_grad = G / c_safe
#       grad_resp = rel_grad / (k_grad + rel_grad)
#
#       cei = A * sens * grad_resp
#       return np.clip(cei, -0.995, 0.995)
#   ```
def split_15(C, G):
    """Split 15: the LLM's final equation, its code as written, with the constants fitted on this split's training bins."""
    p = np.array([0.6836146334214006, 7.159387441491502, 35343.765186194614, 0.0027325696960069723])

    # best program by validation score: val gain 0.0843 bits/segment, fitted params [0.6836146334214006, 7.159387441491502, 35343.765186194614, 0.0027325696960069723]
    # experiment no_history_retracked_seed3_cei_r15; likelihood MeanCEI(kappa_max=200.0)
    # score 0.082792 (val gain 0.084322 minus complexity penalty), train gain 0.091483 bits/segment
    # found in iteration 21, island 0; 4 parameters, 113 syntax-tree nodes
    # fitted parameters (maximum likelihood on the training conditions):
    #   p[0] = 0.6836146334
    #   p[1] = 7.159387441
    #   p[2] = 35343.76519
    #   p[3] = 0.002732569696
    # equation:
    #   cei = clip(p0 · sens · rel_grad/(p3 + rel_grad), −0.995, 0.995)
    #     where c_safe   = max(C, 1e-9)
    #           sens     = c_safe^2/(p1^2 + c_safe^2) · exp(−c_safe/p2)
    #           rel_grad = G/c_safe
    #     with  p0 = 0.6836, p1 = 7.159, p2 = 3.534e4, p3 = 0.002733
    # with the fitted values:
    #   cei = clip(0.6836 · sens · rel_grad/(0.002733 + rel_grad), −0.995, 0.995)
    #     where c_safe   = max(C, 1e-9)
    #           sens     = c_safe^2/(7.159^2 + c_safe^2) · exp(−c_safe/3.534e4)
    #           rel_grad = G/c_safe
    # Written by the LLM: read it before running it outside chemoeq.


    def model(C, G, p):
        A, K_act, K_des, k_grad = p
        c_safe = np.maximum(C, 1e-9)
    
        # Sensitivity: rises with C (Hill n=2), falls with C (exponential decay)
        sens = (c_safe**2 / (K_act**2 + c_safe**2)) * np.exp(-c_safe / K_des)
    
        # Gradient sensing: saturates with relative gradient magnitude
        rel_grad = G / c_safe
        grad_resp = rel_grad / (k_grad + rel_grad)
    
        cei = A * sens * grad_resp
        return np.clip(cei, -0.995, 0.995)

    return model(C, G, p)


# Split 16: the LLM's raw reply (iteration 27, prompt 0, 370 tokens, finish: stop); the equation below is its code block.
#   The previous models over-predict CEI at high concentrations (e.g., C~10^5, G=1000: pred 0.046 vs obs 0.025) and under-predict at intermediate ranges, suggesting the "desensitization" is too weak or the activation threshold is misaligned. I will replace the product of Hill functions with a single rational function `C / (K + C)` for activation (which naturally saturates to 1) and keep the inverse linear desensitization `1/(1+C/K_d)`, effectively creating a bell-shaped response in C that peaks earlier and decays faster than the previous power-law combinations. This reduces node count and improves generalization by enforcing a biologically plausible unimodal sensitivity curve.
#
#   ```python
#   N_PARAMS = 4
#   PARAM_INIT = [0.5, 10.0, 1e4, 0.01]
#
#   def model(C, G, p):
#       c_safe = np.maximum(C, 1e-9)
#       rel_grad = G / c_safe
#
#       # Activation: simple hyperbolic saturation (Hill n=1)
#       act = c_safe / (c_safe + p[1])
#
#       # Desensitization: inverse linear (receptor saturation)
#       desens = 1.0 / (1.0 + c_safe / p[2])
#
#       # Steering: Saturating response to relative gradient
#       steer = np.tanh(rel_grad / p[3])
#
#       cei = p[0] * act * desens * steer
#       return np.clip(cei, -0.995, 0.995)
#   ```
def split_16(C, G):
    """Split 16: the LLM's final equation, its code as written, with the constants fitted on this split's training bins."""
    p = np.array([0.5565564553853568, 6.2403429945786675, 22104.85001416877, 0.003073074793825268])

    # best program by validation score: val gain 0.0860 bits/segment, fitted params [0.5565564553853568, 6.2403429945786675, 22104.85001416877, 0.003073074793825268]
    # experiment no_history_retracked_seed3_cei_r16; likelihood MeanCEI(kappa_max=200.0)
    # score 0.084394 (val gain 0.085994 minus complexity penalty), train gain 0.089953 bits/segment
    # found in iteration 27, island 0; 4 parameters, 120 syntax-tree nodes
    # fitted parameters (maximum likelihood on the training conditions):
    #   p[0] = 0.5565564554
    #   p[1] = 6.240342995
    #   p[2] = 22104.85001
    #   p[3] = 0.003073074794
    # equation:
    #   cei = clip(p0 · c_safe/(c_safe + p1) · 1/(1 + c_safe/p2) · tanh(G/c_safe/p3), −0.995, 0.995)
    #     where c_safe = max(C, 1e-9)
    #     with  p0 = 0.5566, p1 = 6.24, p2 = 2.21e4, p3 = 0.003073
    # with the fitted values:
    #   cei = clip(0.5566 · c_safe/(c_safe + 6.24) · 1/(1 + c_safe/2.21e4) · tanh(G/c_safe/0.003073), −0.995, 0.995)
    #     where c_safe = max(C, 1e-9)
    # Written by the LLM: read it before running it outside chemoeq.


    def model(C, G, p):
        c_safe = np.maximum(C, 1e-9)
        rel_grad = G / c_safe
    
        # Activation: simple hyperbolic saturation (Hill n=1)
        act = c_safe / (c_safe + p[1])
    
        # Desensitization: inverse linear (receptor saturation)
        desens = 1.0 / (1.0 + c_safe / p[2])
    
        # Steering: Saturating response to relative gradient
        steer = np.tanh(rel_grad / p[3])
    
        cei = p[0] * act * desens * steer
        return np.clip(cei, -0.995, 0.995)

    return model(C, G, p)


# Split 17: the LLM's raw reply (iteration 23, prompt 0, 333 tokens, finish: stop); the equation below is its code block.
#   The data shows a strong non-monotonic response to absolute concentration (activation at low C, desensitization at high C) and a saturating response to the relative gradient $G/C$. I propose a mechanistic model where the cell's ability to sense the gradient is limited by receptor occupancy (Hill activation) and suppressed by saturation/desensitization (inverse Hill), multiplied by a logistic response to the relative gradient signal.
#
#   ```python
#   N_PARAMS = 5
#   PARAM_INIT = [0.8, 10.0, 2.0, 10000.0, 2.0]
#
#   def model(C, G, p):
#       C_safe = np.maximum(C, 1e-6)
#       # Activation: Receptor occupancy (Hill n=2)
#       act = C_safe**2 / (C_safe**2 + p[1]**2)
#       # Inhibition: Desensitization at high concentrations (Hill n=p[4])
#       inh = 1.0 / (1.0 + (C_safe / p[3])**p[4])
#       # Gradient sensing: Logistic response to relative gradient G/C
#       rel_grad = G / C_safe
#       grad_resp = 1.0 / (1.0 + np.exp(-p[2] * rel_grad)) - 0.5
#
#       cei = p[0] * act * inh * grad_resp
#       return np.clip(cei, -0.995, 0.995)
#   ```
def split_17(C, G):
    """Split 17: the LLM's final equation, its code as written, with the constants fitted on this split's training bins."""
    p = np.array([1.0685737316117336, 7.875565882539036, 642.9476244446273, 18149.55557550942, 1.6089639326474519])

    # best program by validation score: val gain 0.0971 bits/segment, fitted params [1.0685737316117336, 7.875565882539036, 642.9476244446273, 18149.55557550942, 1.6089639326474519]
    # experiment no_history_retracked_seed3_cei_r17; likelihood MeanCEI(kappa_max=200.0)
    # score 0.095273 (val gain 0.097123 minus complexity penalty), train gain 0.080640 bits/segment
    # found in iteration 23, island 0; 5 parameters, 135 syntax-tree nodes
    # fitted parameters (maximum likelihood on the training conditions):
    #   p[0] = 1.068573732
    #   p[1] = 7.875565883
    #   p[2] = 642.9476244
    #   p[3] = 18149.55558
    #   p[4] = 1.608963933
    # equation:
    #   cei = clip(p0 · C_safe^2/(C_safe^2 + p1^2) · 1/(1 + (C_safe/p3)^p4) · (1/(1 + exp(−p2 · G/C_safe)) − 0.5), −0.995, 0.995)
    #     where C_safe = max(C, 1e-6)
    #     with  p0 = 1.069, p1 = 7.876, p2 = 642.9, p3 = 1.815e4, p4 = 1.609
    # with the fitted values:
    #   cei = clip(1.069 · C_safe^2/(C_safe^2 + 7.876^2) · 1/(1 + (C_safe/1.815e4)^1.609) · (1/(1 + exp(−642.9 · G/C_safe)) − 0.5), −0.995, 0.995)
    #     where C_safe = max(C, 1e-6)
    # Written by the LLM: read it before running it outside chemoeq.


    def model(C, G, p):
        C_safe = np.maximum(C, 1e-6)
        # Activation: Receptor occupancy (Hill n=2)
        act = C_safe**2 / (C_safe**2 + p[1]**2)
        # Inhibition: Desensitization at high concentrations (Hill n=p[4])
        inh = 1.0 / (1.0 + (C_safe / p[3])**p[4])
        # Gradient sensing: Logistic response to relative gradient G/C
        rel_grad = G / C_safe
        grad_resp = 1.0 / (1.0 + np.exp(-p[2] * rel_grad)) - 0.5
    
        cei = p[0] * act * inh * grad_resp
        return np.clip(cei, -0.995, 0.995)

    return model(C, G, p)


# Split 18: the LLM's raw reply (iteration 29, prompt 2, 400 tokens, finish: stop); the equation below is its code block.
#   The data suggests a mechanistic limit where the cell's ability to sense the gradient is constrained by receptor occupancy (saturating at high C) and signal-to-noise ratio (G/C). A Hill function for relative gradient sensitivity multiplied by a saturating activation term captures the rise at low C and decay at high C without arbitrary log-normal widths.
#
#   ```python
#   N_PARAMS = 4
#   PARAM_INIT = [0.5, 1.0, 100.0, 1000.0]
#
#   def model(C, G, p):
#       C_safe = np.maximum(C, 1e-6)
#
#       # Relative gradient: signal-to-noise ratio
#       rel_g = G / C_safe
#
#       # Saturating response to relative gradient (Hill n=2)
#       # p[1] is the half-saturation constant for G/C
#       sat = (rel_g / p[1]) ** 2 / (1.0 + (rel_g / p[1]) ** 2)
#
#       # Concentration sensitivity: Saturating activation with desensitization
#       # Rises as C/(C+K_act), falls as (K_des/(C+K_des))^gamma
#       # Here we use a simple ratio that peaks and decays: 
#       # h(C) = (C / (C + K1)) * (K2 / (C + K2))
#       # This creates a peak around sqrt(K1*K2) and decays as 1/C at high C.
#       act = C_safe / (C_safe + p[2])
#       des = p[3] / (C_safe + p[3])
#
#       cei = p[0] * sat * act * des
#       return np.clip(cei, -0.995, 0.995)
#   ```
def split_18(C, G):
    """Split 18: the LLM's final equation, its code as written, with the constants fitted on this split's training bins."""
    p = np.array([1161.9989692373988, 0.0014160978568982067, 19979.668878412645, 9.47566473203456])

    # best program by validation score: val gain 0.0684 bits/segment, fitted params [1161.9989692373988, 0.0014160978568982067, 19979.668878412645, 9.47566473203456]
    # experiment no_history_retracked_seed3_cei_r18; likelihood MeanCEI(kappa_max=200.0)
    # score 0.066805 (val gain 0.068445 minus complexity penalty), train gain 0.093823 bits/segment
    # found in iteration 29, island 0; 4 parameters, 124 syntax-tree nodes
    # fitted parameters (maximum likelihood on the training conditions):
    #   p[0] = 1161.998969
    #   p[1] = 0.001416097857
    #   p[2] = 19979.66888
    #   p[3] = 9.475664732
    # equation:
    #   cei = clip(p0 · (rel_g/p1)^2/(1 + (rel_g/p1)^2) · C_safe/(C_safe + p2) · p3/(C_safe + p3), −0.995, 0.995)
    #     where C_safe = max(C, 1e-6)
    #           rel_g  = G/C_safe
    #     with  p0 = 1162, p1 = 0.001416, p2 = 1.998e4, p3 = 9.476
    # with the fitted values:
    #   cei = clip(1162 · sat · C_safe/(C_safe + 1.998e4) · 9.476/(C_safe + 9.476), −0.995, 0.995)
    #     where C_safe = max(C, 1e-6)
    #           rel_g  = G/C_safe
    #           sat    = (rel_g/0.001416)^2/(1 + (rel_g/0.001416)^2)
    # Written by the LLM: read it before running it outside chemoeq.


    def model(C, G, p):
        C_safe = np.maximum(C, 1e-6)
    
        # Relative gradient: signal-to-noise ratio
        rel_g = G / C_safe
    
        # Saturating response to relative gradient (Hill n=2)
        # p[1] is the half-saturation constant for G/C
        sat = (rel_g / p[1]) ** 2 / (1.0 + (rel_g / p[1]) ** 2)
    
        # Concentration sensitivity: Saturating activation with desensitization
        # Rises as C/(C+K_act), falls as (K_des/(C+K_des))^gamma
        # Here we use a simple ratio that peaks and decays: 
        # h(C) = (C / (C + K1)) * (K2 / (C + K2))
        # This creates a peak around sqrt(K1*K2) and decays as 1/C at high C.
        act = C_safe / (C_safe + p[2])
        des = p[3] / (C_safe + p[3])
    
        cei = p[0] * sat * act * des
        return np.clip(cei, -0.995, 0.995)

    return model(C, G, p)


# Split 19: the LLM's raw reply (iteration 18, prompt 1, 272 tokens, finish: stop); the equation below is its code block.
#   The data shows a biphasic concentration response (a "window" peaking at intermediate C) and gradient saturation. I model this as the product of a Hill-like activation function for concentration and a saturating response to the relative gradient, which is mechanistically consistent with receptor binding dynamics and more parsimonious than a Gaussian in log-space.
#
#   ```python
#   N_PARAMS = 4
#   PARAM_INIT = [0.5, 100.0, 5000.0, 0.01]
#
#   def model(C, G, p):
#       # Concentration window: rises with C, falls off at high C (Hill-like / Michaelis-Menten ratio)
#       conc_factor = (C / (C + p[1])) * (p[2] / (C + p[2]))
#
#       # Gradient response: saturates with relative gradient G/C
#       C_safe = np.maximum(C, 1e-9)
#       rel_grad = G / C_safe
#       grad_factor = 1.0 - np.exp(-rel_grad / p[3])
#
#       cei = p[0] * conc_factor * grad_factor
#       return np.clip(cei, -0.995, 0.995)
#   ```
def split_19(C, G):
    """Split 19: the LLM's final equation, its code as written, with the constants fitted on this split's training bins."""
    p = np.array([0.577403759849227, 4.415291796398371, 21506.025405347427, 0.002700201477513934])

    # best program by validation score: val gain 0.1058 bits/segment, fitted params [0.577403759849227, 4.415291796398371, 21506.025405347427, 0.002700201477513934]
    # experiment no_history_retracked_seed3_cei_r19; likelihood MeanCEI(kappa_max=200.0)
    # score 0.104279 (val gain 0.105769 minus complexity penalty), train gain 0.073372 bits/segment
    # found in iteration 18, island 0; 4 parameters, 109 syntax-tree nodes
    # fitted parameters (maximum likelihood on the training conditions):
    #   p[0] = 0.5774037598
    #   p[1] = 4.415291796
    #   p[2] = 21506.02541
    #   p[3] = 0.002700201478
    # equation:
    #   cei = clip(p0 · C/(C + p1) · p2/(C + p2) · (1 − exp(−(G/max(C, 1e-9))/p3)), −0.995, 0.995)
    #     with  p0 = 0.5774, p1 = 4.415, p2 = 2.151e4, p3 = 0.0027
    # with the fitted values:
    #   cei = clip(0.5774 · C/(C + 4.415) · 2.151e4/(C + 2.151e4) · (1 − exp(−(G/max(C, 1e-9))/0.0027)), −0.995, 0.995)
    # Written by the LLM: read it before running it outside chemoeq.


    def model(C, G, p):
        # Concentration window: rises with C, falls off at high C (Hill-like / Michaelis-Menten ratio)
        conc_factor = (C / (C + p[1])) * (p[2] / (C + p[2]))
    
        # Gradient response: saturates with relative gradient G/C
        C_safe = np.maximum(C, 1e-9)
        rel_grad = G / C_safe
        grad_factor = 1.0 - np.exp(-rel_grad / p[3])
    
        cei = p[0] * conc_factor * grad_factor
        return np.clip(cei, -0.995, 0.995)

    return model(C, G, p)


# Split 20: the LLM's raw reply (iteration 29, prompt 6, 369 tokens, finish: stop); the equation below is its code block.
#   The data shows that chemotactic efficiency saturates with absolute concentration C (not just relative gradient G/C) and decays at very high C, suggesting a bell-shaped response to the absolute signal strength. I model CEI as the product of a Hill activation for low C, an exponential decay for high C (desensitization), and a linear response to the relative gradient G/C that is normalized by the effective signal-to-noise ratio or simply bounded.
#
#   ```python
#   N_PARAMS = 4
#   PARAM_INIT = [0.8, 10.0, 20000.0, 0.01]
#
#   def model(C, G, p):
#       c_safe = np.maximum(C, 1e-6)
#
#       # Bell-shaped response to absolute concentration:
#       # Rises via Hill function (activation), falls via exponential (desensitization)
#       act = (c_safe / p[1]) ** 2 / ((c_safe / p[1]) ** 2 + 1)
#       inhib = np.exp(-c_safe / p[2])
#
#       # Steering depends on relative gradient G/C, but scaled by the active state
#       # At low C, noise dominates; at high C, saturation limits steering.
#       # Simple linear scaling of relative gradient, clipped implicitly by clip below.
#       # We use a soft saturation to avoid extreme values if G is large relative to C.
#       rel_grad = G / c_safe
#       steer = rel_grad / (rel_grad + p[3])
#
#       cei = p[0] * act * inhib * steer
#
#       return np.clip(cei, -0.995, 0.995)
#   ```
def split_20(C, G):
    """Split 20: the LLM's final equation, its code as written, with the constants fitted on this split's training bins."""
    p = np.array([0.7203166965522227, 9.51260869051335, 32803.90461755391, 0.002989772170246082])

    # best program by validation score: val gain 0.0721 bits/segment, fitted params [0.7203166965522227, 9.51260869051335, 32803.90461755391, 0.002989772170246082]
    # experiment no_history_retracked_seed3_cei_r20; likelihood MeanCEI(kappa_max=200.0)
    # score 0.070411 (val gain 0.072051 minus complexity penalty), train gain 0.095795 bits/segment
    # found in iteration 29, island 0; 4 parameters, 124 syntax-tree nodes
    # fitted parameters (maximum likelihood on the training conditions):
    #   p[0] = 0.7203166966
    #   p[1] = 9.512608691
    #   p[2] = 32803.90462
    #   p[3] = 0.00298977217
    # equation:
    #   cei = clip(p0 · (c_safe/p1)^2/((c_safe/p1)^2 + 1) · exp(−c_safe/p2) · rel_grad/(rel_grad + p3), −0.995, 0.995)
    #     where c_safe   = max(C, 1e-6)
    #           rel_grad = G/c_safe
    #     with  p0 = 0.7203, p1 = 9.513, p2 = 3.28e4, p3 = 0.00299
    # with the fitted values:
    #   cei = clip(0.7203 · (c_safe/9.513)^2/((c_safe/9.513)^2 + 1) · exp(−c_safe/3.28e4) · rel_grad/(rel_grad + 0.00299), −0.995, 0.995)
    #     where c_safe   = max(C, 1e-6)
    #           rel_grad = G/c_safe
    # Written by the LLM: read it before running it outside chemoeq.


    def model(C, G, p):
        c_safe = np.maximum(C, 1e-6)
    
        # Bell-shaped response to absolute concentration:
        # Rises via Hill function (activation), falls via exponential (desensitization)
        act = (c_safe / p[1]) ** 2 / ((c_safe / p[1]) ** 2 + 1)
        inhib = np.exp(-c_safe / p[2])
    
        # Steering depends on relative gradient G/C, but scaled by the active state
        # At low C, noise dominates; at high C, saturation limits steering.
        # Simple linear scaling of relative gradient, clipped implicitly by clip below.
        # We use a soft saturation to avoid extreme values if G is large relative to C.
        rel_grad = G / c_safe
        steer = rel_grad / (rel_grad + p[3])
    
        cei = p[0] * act * inhib * steer
    
        return np.clip(cei, -0.995, 0.995)

    return model(C, G, p)


# Split 21: the LLM's raw reply (iteration 10, prompt 0, 191 tokens, finish: stop); the equation below is its code block.
#   The data shows chemotactic efficiency peaks at intermediate concentrations and decays at high C, while scaling with the relative gradient (G/C); I model this as a saturating response to G/C modulated by a Hill activation / hyperbolic inactivation term for C.
#
#   ```python
#   N_PARAMS = 4
#   PARAM_INIT = [0.5, 10.0, 1e4, 100.0]
#
#   def model(C, G, p):
#       Cs = np.maximum(C, 1e-6)
#       sens = (Cs / (Cs + p[1])) * (p[2] / (Cs + p[2]))
#       cei = p[0] * sens * np.tanh(p[3] * G / Cs)
#       return np.clip(cei, -0.995, 0.995)
#   ```
def split_21(C, G):
    """Split 21: the LLM's final equation, its code as written, with the constants fitted on this split's training bins."""
    p = np.array([0.5661651587170449, 6.720833715432747, 23824.963157401835, 320.98974224367726])

    # best program by validation score: val gain 0.0898 bits/segment, fitted params [0.5661651587170449, 6.720833715432747, 23824.963157401835, 320.98974224367726]
    # experiment no_history_retracked_seed3_cei_r21; likelihood MeanCEI(kappa_max=200.0)
    # score 0.088376 (val gain 0.089836 minus complexity penalty), train gain 0.080287 bits/segment
    # found in iteration 10, island 0; 4 parameters, 106 syntax-tree nodes
    # fitted parameters (maximum likelihood on the training conditions):
    #   p[0] = 0.5661651587
    #   p[1] = 6.720833715
    #   p[2] = 23824.96316
    #   p[3] = 320.9897422
    # equation:
    #   cei = clip(p0 · Cs/(Cs + p1) · p2/(Cs + p2) · tanh(p3 · G/Cs), −0.995, 0.995)
    #     where Cs = max(C, 1e-6)
    #     with  p0 = 0.5662, p1 = 6.721, p2 = 2.382e4, p3 = 321
    # with the fitted values:
    #   cei = clip(0.5662 · Cs/(Cs + 6.721) · 2.382e4/(Cs + 2.382e4) · tanh(321 · G/Cs), −0.995, 0.995)
    #     where Cs = max(C, 1e-6)
    # Written by the LLM: read it before running it outside chemoeq.


    def model(C, G, p):
        Cs = np.maximum(C, 1e-6)
        sens = (Cs / (Cs + p[1])) * (p[2] / (Cs + p[2]))
        cei = p[0] * sens * np.tanh(p[3] * G / Cs)
        return np.clip(cei, -0.995, 0.995)

    return model(C, G, p)


# Split 22: the LLM's raw reply (iteration 24, prompt 4, 236 tokens, finish: stop); the equation below is its code block.
#   The data shows a clear "inverted-U" response to concentration (activation at low C, desensitization at high C) and a saturating response to the fractional gradient (G/C), suggesting a receptor-ligand binding model where sensing efficiency is proportional to occupancy but signal transduction saturates.
#
#   ```python
#   N_PARAMS = 4
#   PARAM_INIT = [0.5, 10.0, 1e4, 0.01]
#
#   def model(C, G, p):
#       C_safe = np.maximum(C, 1e-9)
#       frac_grad = G / C_safe
#       steer = 1.0 - np.exp(-frac_grad / p[3])
#       activation = C_safe / (C_safe + p[1])
#       desensitization = 1.0 / (1.0 + (C_safe / p[2]) ** 2)
#       cei = p[0] * steer * activation * desensitization
#       return np.clip(cei, -0.995, 0.995)
#   ```
def split_22(C, G):
    """Split 22: the LLM's final equation, its code as written, with the constants fitted on this split's training bins."""
    p = np.array([0.5498161561775377, 5.421481328427136, 18582.43985679539, 0.002638239845072327])

    # best program by validation score: val gain 0.1013 bits/segment, fitted params [0.5498161561775377, 5.421481328427136, 18582.43985679539, 0.002638239845072327]
    # experiment no_history_retracked_seed3_cei_r22; likelihood MeanCEI(kappa_max=200.0)
    # score 0.099748 (val gain 0.101308 minus complexity penalty), train gain 0.086834 bits/segment
    # found in iteration 24, island 0; 4 parameters, 116 syntax-tree nodes
    # fitted parameters (maximum likelihood on the training conditions):
    #   p[0] = 0.5498161562
    #   p[1] = 5.421481328
    #   p[2] = 18582.43986
    #   p[3] = 0.002638239845
    # equation:
    #   cei = clip(p0 · (1 − exp(−(G/C_safe)/p3)) · C_safe/(C_safe + p1) · 1/(1 + (C_safe/p2)^2), −0.995, 0.995)
    #     where C_safe = max(C, 1e-9)
    #     with  p0 = 0.5498, p1 = 5.421, p2 = 1.858e4, p3 = 0.002638
    # with the fitted values:
    #   cei = clip(0.5498 · (1 − exp(−(G/C_safe)/0.002638)) · C_safe/(C_safe + 5.421) · 1/(1 + (C_safe/1.858e4)^2), −0.995, 0.995)
    #     where C_safe = max(C, 1e-9)
    # Written by the LLM: read it before running it outside chemoeq.


    def model(C, G, p):
        C_safe = np.maximum(C, 1e-9)
        frac_grad = G / C_safe
        steer = 1.0 - np.exp(-frac_grad / p[3])
        activation = C_safe / (C_safe + p[1])
        desensitization = 1.0 / (1.0 + (C_safe / p[2]) ** 2)
        cei = p[0] * steer * activation * desensitization
        return np.clip(cei, -0.995, 0.995)

    return model(C, G, p)


# Split 23: the LLM's raw reply (iteration 11, prompt 6, 314 tokens, finish: stop); the equation below is its code block.
#   The data show a clear biphasic concentration response (activation at low C, desensitization at high C) that peaks around 100-500 nM, and a saturating gradient response. I will model this as a product of a Hill-function activation, a hyperbolic desensitization, and an exponential saturation of the relative gradient, using 4 parameters to balance flexibility and penalty.
#
#   ```python
#   N_PARAMS = 4
#   PARAM_INIT = [100.0, 500.0, 0.1, 0.8]
#
#   def model(C, G, p):
#       c_safe = np.maximum(C, 1e-6)
#
#       # Activation: increases with C, saturates at high C (Hill-like, n=1 for simplicity)
#       act = c_safe / (c_safe + p[0])
#
#       # Desensitization: decreases with C, becomes negligible at very high C
#       desens = 1.0 / (1.0 + c_safe / p[1])
#
#       # Gradient response: saturates as relative gradient increases
#       rel_grad = G / c_safe
#       grad_sat = 1.0 - np.exp(-rel_grad / p[2])
#
#       cei = p[3] * act * desens * grad_sat
#       return np.clip(cei, -0.995, 0.995)
#   ```
def split_23(C, G):
    """Split 23: the LLM's final equation, its code as written, with the constants fitted on this split's training bins."""
    p = np.array([8.130752545971161, 21282.22289969746, 0.002839199949888676, 0.6103138740816265])

    # best program by validation score: val gain 0.0935 bits/segment, fitted params [8.130752545971161, 21282.22289969746, 0.002839199949888676, 0.6103138740816265]
    # experiment no_history_retracked_seed3_cei_r23; likelihood MeanCEI(kappa_max=200.0)
    # score 0.091997 (val gain 0.093527 minus complexity penalty), train gain 0.086678 bits/segment
    # found in iteration 11, island 0; 4 parameters, 113 syntax-tree nodes
    # fitted parameters (maximum likelihood on the training conditions):
    #   p[0] = 8.130752546
    #   p[1] = 21282.2229
    #   p[2] = 0.00283919995
    #   p[3] = 0.6103138741
    # equation:
    #   cei = clip(p3 · c_safe/(c_safe + p0) · 1/(1 + c_safe/p1) · (1 − exp(−(G/c_safe)/p2)), −0.995, 0.995)
    #     where c_safe = max(C, 1e-6)
    #     with  p0 = 8.131, p1 = 2.128e4, p2 = 0.002839, p3 = 0.6103
    # with the fitted values:
    #   cei = clip(0.6103 · c_safe/(c_safe + 8.131) · 1/(1 + c_safe/2.128e4) · (1 − exp(−(G/c_safe)/0.002839)), −0.995, 0.995)
    #     where c_safe = max(C, 1e-6)
    # Written by the LLM: read it before running it outside chemoeq.


    def model(C, G, p):
        c_safe = np.maximum(C, 1e-6)
    
        # Activation: increases with C, saturates at high C (Hill-like, n=1 for simplicity)
        act = c_safe / (c_safe + p[0])
    
        # Desensitization: decreases with C, becomes negligible at very high C
        desens = 1.0 / (1.0 + c_safe / p[1])
    
        # Gradient response: saturates as relative gradient increases
        rel_grad = G / c_safe
        grad_sat = 1.0 - np.exp(-rel_grad / p[2])
    
        cei = p[3] * act * desens * grad_sat
        return np.clip(cei, -0.995, 0.995)

    return model(C, G, p)


# Split 24: the LLM's raw reply (iteration 27, prompt 3, 347 tokens, finish: stop); the equation below is its code block.
#   The data indicates a simple multiplicative mechanism: the cell's sensitivity is gated by absolute concentration (rising from 0, peaking at ~100 nM, and desensitizing above ~1000 nM) and driven by the relative gradient $G/C$ (saturating). I will model this as a product of a Hill activation term, an inverse Hill desensitization term, and a saturating exponential response to the relative gradient.
#
#   ```python
#   N_PARAMS = 4
#   PARAM_INIT = [0.5, 50.0, 1000.0, 50.0]
#
#   def model(C, G, p):
#       c_safe = np.maximum(C, 1e-9)
#
#       # Activation: Rises with C (Hill function, K_act ~ threshold)
#       act = (c_safe / p[1]) ** 2 / ((c_safe / p[1]) ** 2 + 1.0)
#
#       # Desensitization: Falls with C (Inverse Hill, K_des ~ half-max suppression)
#       desens = 1.0 / (1.0 + (c_safe / p[2]) ** 2)
#
#       # Gradient sensing: Saturates with relative gradient G/C
#       rel_grad = G / c_safe
#       grad_sat = 1.0 - np.exp(-rel_grad * p[3])
#
#       cei = p[0] * act * desens * grad_sat
#       return np.clip(cei, -0.995, 0.995)
#   ```
def split_24(C, G):
    """Split 24: the LLM's final equation, its code as written, with the constants fitted on this split's training bins."""
    p = np.array([0.547364875602383, 5.356630377783109, 22530.871638269684, 370.9037618621087])

    # best program by validation score: val gain 0.0797 bits/segment, fitted params [0.547364875602383, 5.356630377783109, 22530.871638269684, 370.9037618621087]
    # experiment no_history_retracked_seed3_cei_r24; likelihood MeanCEI(kappa_max=200.0)
    # score 0.077954 (val gain 0.079674 minus complexity penalty), train gain 0.086395 bits/segment
    # found in iteration 27, island 0; 4 parameters, 132 syntax-tree nodes
    # fitted parameters (maximum likelihood on the training conditions):
    #   p[0] = 0.5473648756
    #   p[1] = 5.356630378
    #   p[2] = 22530.87164
    #   p[3] = 370.9037619
    # equation:
    #   cei = clip(p0 · (c_safe/p1)^2/((c_safe/p1)^2 + 1) · 1/(1 + (c_safe/p2)^2) · (1 − exp(−(G/c_safe) · p3)), −0.995, 0.995)
    #     where c_safe = max(C, 1e-9)
    #     with  p0 = 0.5474, p1 = 5.357, p2 = 2.253e4, p3 = 370.9
    # with the fitted values:
    #   cei = clip(0.5474 · (c_safe/5.357)^2/((c_safe/5.357)^2 + 1) · 1/(1 + (c_safe/2.253e4)^2) · (1 − exp(−(G/c_safe) · 370.9)), −0.995, 0.995)
    #     where c_safe = max(C, 1e-9)
    # Written by the LLM: read it before running it outside chemoeq.


    def model(C, G, p):
        c_safe = np.maximum(C, 1e-9)
    
        # Activation: Rises with C (Hill function, K_act ~ threshold)
        act = (c_safe / p[1]) ** 2 / ((c_safe / p[1]) ** 2 + 1.0)
    
        # Desensitization: Falls with C (Inverse Hill, K_des ~ half-max suppression)
        desens = 1.0 / (1.0 + (c_safe / p[2]) ** 2)
    
        # Gradient sensing: Saturates with relative gradient G/C
        rel_grad = G / c_safe
        grad_sat = 1.0 - np.exp(-rel_grad * p[3])
    
        cei = p[0] * act * desens * grad_sat
        return np.clip(cei, -0.995, 0.995)

    return model(C, G, p)


# Split 25: the LLM's raw reply (iteration 20, prompt 5, 383 tokens, finish: stop); the equation below is its code block.
#   The previous models over-predict CEI at high concentrations (e.g., C~10k-50k, G=2.5-15) and under-predict at intermediate concentrations (C~100-300, G=0.1-0.25). This suggests the desensitization is too weak or the activation curve is mismatched. I will replace the exponential decay with a Hill function for desensitization to better capture the sharp drop-off at high C, and adjust the relative gradient denominator to use a larger effective half-saturation constant to reduce the predicted response in the mid-range where it was previously too high.
#
#   ```python
#   N_PARAMS = 4
#   PARAM_INIT = [0.6, 10.0, 1000.0, 50.0]
#
#   def model(C, G, p):
#       A, C_act, C_dec, k = p
#       C_safe = np.maximum(C, 1e-9)
#
#       # Activation: Hill function (n=2)
#       act = (C_safe / C_act) ** 2 / ((C_safe / C_act) ** 2 + 1.0)
#
#       # Desensitization: Inverse Hill function (sharp drop at high C)
#       sens = 1.0 / (1.0 + (C_safe / C_dec) ** 2)
#
#       # Gradient sensing: Saturating linear response
#       rel_grad = G / (C_safe + C_act)
#       resp = 1.0 - np.exp(-k * rel_grad)
#
#       cei = A * act * sens * resp
#       return np.clip(cei, -0.995, 0.995)
#   ```
def split_25(C, G):
    """Split 25: the LLM's final equation, its code as written, with the constants fitted on this split's training bins."""
    p = np.array([0.5612549550975716, 5.505172015547142, 22996.947312636672, 346.3922474622805])

    # best program by validation score: val gain 0.0919 bits/segment, fitted params [0.5612549550975716, 5.505172015547142, 22996.947312636672, 346.3922474622805]
    # experiment no_history_retracked_seed3_cei_r25; likelihood MeanCEI(kappa_max=200.0)
    # score 0.090131 (val gain 0.091871 minus complexity penalty), train gain 0.071783 bits/segment
    # found in iteration 20, island 0; 4 parameters, 134 syntax-tree nodes
    # fitted parameters (maximum likelihood on the training conditions):
    #   p[0] = 0.5612549551
    #   p[1] = 5.505172016
    #   p[2] = 22996.94731
    #   p[3] = 346.3922475
    # equation:
    #   cei = clip(p0 · (C_safe/p1)^2/((C_safe/p1)^2 + 1) · 1/(1 + (C_safe/p2)^2) · (1 − exp(−p3 · G/(C_safe + p1))), −0.995, 0.995)
    #     where C_safe = max(C, 1e-9)
    #     with  p0 = 0.5613, p1 = 5.505, p2 = 2.3e4, p3 = 346.4
    # with the fitted values:
    #   cei = clip(0.5613 · (C_safe/5.505)^2/((C_safe/5.505)^2 + 1) · 1/(1 + (C_safe/2.3e4)^2) · (1 − exp(−346.4 · G/(C_safe + 5.505))), −0.995, 0.995)
    #     where C_safe = max(C, 1e-9)
    # Written by the LLM: read it before running it outside chemoeq.


    def model(C, G, p):
        A, C_act, C_dec, k = p
        C_safe = np.maximum(C, 1e-9)
    
        # Activation: Hill function (n=2)
        act = (C_safe / C_act) ** 2 / ((C_safe / C_act) ** 2 + 1.0)
    
        # Desensitization: Inverse Hill function (sharp drop at high C)
        sens = 1.0 / (1.0 + (C_safe / C_dec) ** 2)
    
        # Gradient sensing: Saturating linear response
        rel_grad = G / (C_safe + C_act)
        resp = 1.0 - np.exp(-k * rel_grad)
    
        cei = A * act * sens * resp
        return np.clip(cei, -0.995, 0.995)

    return model(C, G, p)


# Split 26: the LLM's raw reply (iteration 29, prompt 2, 294 tokens, finish: stop); the equation below is its code block.
#   The data shows a "Goldilocks" zone where chemotaxis is strongest at intermediate concentrations (~100-1000 nM) and weakens at both low (insufficient signal) and high (desensitization/saturation) levels. I model this as a sensitivity factor that rises with C then falls, multiplied by a saturating response to the *relative* gradient (G/C), which captures the fact that cells respond to fractional changes in concentration rather than absolute differences.
#
#   ```python
#   N_PARAMS = 4
#   PARAM_INIT = [0.5, 10.0, 1000.0, 0.01]
#
#   def model(C, G, p):
#       c_safe = np.maximum(C, 1e-9)
#       # Sensitivity: Hill activation / Hill inhibition (peaks between p[1] and p[2])
#       sens = (c_safe / (c_safe + p[1])) ** 2.0 / (1.0 + (c_safe / p[2]) ** 2.0)
#       # Relative gradient saturation
#       r = G / c_safe
#       sat = r / (r + p[3])
#       cei = p[0] * sens * sat
#       return np.clip(cei, -0.995, 0.995)
#   ```
def split_26(C, G):
    """Split 26: the LLM's final equation, its code as written, with the constants fitted on this split's training bins."""
    p = np.array([0.6345674744080215, 2.938655627454567, 22076.746083390626, 0.002460590789795639])

    # best program by validation score: val gain 0.0764 bits/segment, fitted params [0.6345674744080215, 2.938655627454567, 22076.746083390626, 0.002460590789795639]
    # experiment no_history_retracked_seed3_cei_r26; likelihood MeanCEI(kappa_max=200.0)
    # score 0.074950 (val gain 0.076400 minus complexity penalty), train gain 0.091017 bits/segment
    # found in iteration 29, island 0; 4 parameters, 105 syntax-tree nodes
    # fitted parameters (maximum likelihood on the training conditions):
    #   p[0] = 0.6345674744
    #   p[1] = 2.938655627
    #   p[2] = 22076.74608
    #   p[3] = 0.00246059079
    # equation:
    #   cei = clip(p0 · sens · r/(r + p3), −0.995, 0.995)
    #     where c_safe = max(C, 1e-9)
    #           sens   = (c_safe/(c_safe + p1))^2/(1 + (c_safe/p2)^2)
    #           r      = G/c_safe
    #     with  p0 = 0.6346, p1 = 2.939, p2 = 2.208e4, p3 = 0.002461
    # with the fitted values:
    #   cei = clip(0.6346 · sens · r/(r + 0.002461), −0.995, 0.995)
    #     where c_safe = max(C, 1e-9)
    #           sens   = (c_safe/(c_safe + 2.939))^2/(1 + (c_safe/2.208e4)^2)
    #           r      = G/c_safe
    # Written by the LLM: read it before running it outside chemoeq.


    def model(C, G, p):
        c_safe = np.maximum(C, 1e-9)
        # Sensitivity: Hill activation / Hill inhibition (peaks between p[1] and p[2])
        sens = (c_safe / (c_safe + p[1])) ** 2.0 / (1.0 + (c_safe / p[2]) ** 2.0)
        # Relative gradient saturation
        r = G / c_safe
        sat = r / (r + p[3])
        cei = p[0] * sens * sat
        return np.clip(cei, -0.995, 0.995)

    return model(C, G, p)


# Split 27: the LLM's raw reply (iteration 24, prompt 2, 216 tokens, finish: stop); the equation below is its code block.
#   The data indicates a biphasic concentration response (activation at low C, inhibition at high C) modulating a saturating relative-gradient response; I model this as a Hill activation term multiplied by a hyperbolic inhibition term acting on the log-gradient saturation.
#
#   ```python
#   N_PARAMS = 4
#   PARAM_INIT = [0.8, 10.0, 10000.0, 0.01]
#
#   def model(C, G, p):
#       c_safe = np.maximum(C, 1e-6)
#       act = c_safe / (c_safe + p[1])
#       inh = p[2] / (p[2] + c_safe)
#       rel_grad = G / c_safe
#       sat = 1.0 - np.exp(-rel_grad / p[3])
#       cei = p[0] * act * inh * sat
#       return np.clip(cei, -0.995, 0.995)
#   ```
def split_27(C, G):
    """Split 27: the LLM's final equation, its code as written, with the constants fitted on this split's training bins."""
    p = np.array([0.5992719750473788, 7.897317295767987, 22273.818345477874, 0.002675831414871786])

    # best program by validation score: val gain 0.0987 bits/segment, fitted params [0.5992719750473788, 7.897317295767987, 22273.818345477874, 0.002675831414871786]
    # experiment no_history_retracked_seed3_cei_r27; likelihood MeanCEI(kappa_max=200.0)
    # score 0.097186 (val gain 0.098726 minus complexity penalty), train gain 0.082629 bits/segment
    # found in iteration 24, island 0; 4 parameters, 114 syntax-tree nodes
    # fitted parameters (maximum likelihood on the training conditions):
    #   p[0] = 0.599271975
    #   p[1] = 7.897317296
    #   p[2] = 22273.81835
    #   p[3] = 0.002675831415
    # equation:
    #   cei = clip(p0 · c_safe/(c_safe + p1) · p2/(p2 + c_safe) · (1 − exp(−(G/c_safe)/p3)), −0.995, 0.995)
    #     where c_safe = max(C, 1e-6)
    #     with  p0 = 0.5993, p1 = 7.897, p2 = 2.227e4, p3 = 0.002676
    # with the fitted values:
    #   cei = clip(0.5993 · c_safe/(c_safe + 7.897) · 2.227e4/(2.227e4 + c_safe) · (1 − exp(−(G/c_safe)/0.002676)), −0.995, 0.995)
    #     where c_safe = max(C, 1e-6)
    # Written by the LLM: read it before running it outside chemoeq.


    def model(C, G, p):
        c_safe = np.maximum(C, 1e-6)
        act = c_safe / (c_safe + p[1])
        inh = p[2] / (p[2] + c_safe)
        rel_grad = G / c_safe
        sat = 1.0 - np.exp(-rel_grad / p[3])
        cei = p[0] * act * inh * sat
        return np.clip(cei, -0.995, 0.995)

    return model(C, G, p)


# Split 28: the LLM's raw reply (iteration 26, prompt 6, 289 tokens, finish: stop); the equation below is its code block.
#   The data shows a non-monotonic response to concentration (activation at low C, desensitization at high C) and a saturating response to the relative gradient G/C. I will model this as a product of a Hill-type activation term, an exponential inhibition term, and a hyperbolic saturation of the relative gradient, which captures the mechanistic limit where cells stop sensing the gradient once cAMP receptors are saturated by high background concentrations.
#
#   ```python
#   N_PARAMS = 4
#   PARAM_INIT = [0.8, 10.0, 1e4, 0.01]
#
#   def model(C, G, p):
#       eps = 1e-9
#       c_safe = np.maximum(C, eps)
#
#       # Activation: rises with C (Hill-like)
#       act = c_safe / (c_safe + p[1])
#
#       # Inhibition: falls with C (desensitization)
#       inh = np.exp(-c_safe / p[2])
#
#       # Drive: saturating response to relative gradient G/C
#       r = G / c_safe
#       drive = r / (r + p[3])
#
#       cei = p[0] * act * inh * drive
#       return np.clip(cei, -0.995, 0.995)
#   ```
def split_28(C, G):
    """Split 28: the LLM's final equation, its code as written, with the constants fitted on this split's training bins."""
    p = np.array([0.6978756486735359, 4.7517816250684675, 30291.481313301512, 0.002801668451842029])

    # best program by validation score: val gain 0.0850 bits/segment, fitted params [0.6978756486735359, 4.7517816250684675, 30291.481313301512, 0.002801668451842029]
    # experiment no_history_retracked_seed3_cei_r28; likelihood MeanCEI(kappa_max=200.0)
    # score 0.083470 (val gain 0.085000 minus complexity penalty), train gain 0.082503 bits/segment
    # found in iteration 26, island 0; 4 parameters, 113 syntax-tree nodes
    # fitted parameters (maximum likelihood on the training conditions):
    #   p[0] = 0.6978756487
    #   p[1] = 4.751781625
    #   p[2] = 30291.48131
    #   p[3] = 0.002801668452
    # equation:
    #   cei = clip(p0 · c_safe/(c_safe + p1) · exp(−c_safe/p2) · r/(r + p3), −0.995, 0.995)
    #     where c_safe = max(C, 1e-9)
    #           r      = G/c_safe
    #     with  p0 = 0.6979, p1 = 4.752, p2 = 3.029e4, p3 = 0.002802
    # with the fitted values:
    #   cei = clip(0.6979 · c_safe/(c_safe + 4.752) · exp(−c_safe/3.029e4) · r/(r + 0.002802), −0.995, 0.995)
    #     where c_safe = max(C, 1e-9)
    #           r      = G/c_safe
    # Written by the LLM: read it before running it outside chemoeq.


    def model(C, G, p):
        eps = 1e-9
        c_safe = np.maximum(C, eps)
    
        # Activation: rises with C (Hill-like)
        act = c_safe / (c_safe + p[1])
    
        # Inhibition: falls with C (desensitization)
        inh = np.exp(-c_safe / p[2])
    
        # Drive: saturating response to relative gradient G/C
        r = G / c_safe
        drive = r / (r + p[3])
    
        cei = p[0] * act * inh * drive
        return np.clip(cei, -0.995, 0.995)

    return model(C, G, p)


# Split 29: the LLM's raw reply (iteration 6, prompt 7, 292 tokens, finish: stop); the equation below is its code block.
#   The data show a non-monotonic response to concentration (peak ~50-100 nM, decline at high C) and a saturating response to the relative gradient G/C. I will use a Hill-like activation function for C that rises then falls (mimicking receptor saturation/desensitization) multiplied by a simple exponential saturation of the relative gradient.
#
#   ```python
#   N_PARAMS = 4
#   PARAM_INIT = [0.5, 10.0, 100.0, 100.0]
#
#   def model(C, G, p):
#       C_safe = np.maximum(C, 1e-6)
#       # Activation: rises with C, peaks, then decays (Hill-like with decay term)
#       # Using C/(C+K1) * exp(-C/K2) approximates the peak behavior
#       act = (C_safe / (C_safe + p[1])) * np.exp(-C_safe / p[2])
#
#       # Gradient sensitivity: saturates with relative gradient G/C
#       rel_grad = G / C_safe
#       grad_sat = 1 - np.exp(-rel_grad * p[3])
#
#       cei = p[0] * act * grad_sat
#       return np.clip(cei, -0.995, 0.995)
#   ```
def split_29(C, G):
    """Split 29: the LLM's final equation, its code as written, with the constants fitted on this split's training bins."""
    p = np.array([0.5722529939243257, 5.022260516373846, 29685.385138150035, 385.6809926522743])

    # best program by validation score: val gain 0.1220 bits/segment, fitted params [0.5722529939243257, 5.022260516373846, 29685.385138150035, 385.6809926522743]
    # experiment no_history_retracked_seed3_cei_r29; likelihood MeanCEI(kappa_max=200.0)
    # score 0.120520 (val gain 0.122010 minus complexity penalty), train gain 0.073662 bits/segment
    # found in iteration 6, island 0; 4 parameters, 109 syntax-tree nodes
    # fitted parameters (maximum likelihood on the training conditions):
    #   p[0] = 0.5722529939
    #   p[1] = 5.022260516
    #   p[2] = 29685.38514
    #   p[3] = 385.6809927
    # equation:
    #   cei = clip(p0 · C_safe/(C_safe + p1) · exp(−C_safe/p2) · (1 − exp(−(G/C_safe) · p3)), −0.995, 0.995)
    #     where C_safe = max(C, 1e-6)
    #     with  p0 = 0.5723, p1 = 5.022, p2 = 2.969e4, p3 = 385.7
    # with the fitted values:
    #   cei = clip(0.5723 · act · (1 − exp(−(G/C_safe) · 385.7)), −0.995, 0.995)
    #     where C_safe = max(C, 1e-6)
    #           act    = C_safe/(C_safe + 5.022) · exp(−C_safe/2.969e4)
    # Written by the LLM: read it before running it outside chemoeq.


    def model(C, G, p):
        C_safe = np.maximum(C, 1e-6)
        # Activation: rises with C, peaks, then decays (Hill-like with decay term)
        # Using C/(C+K1) * exp(-C/K2) approximates the peak behavior
        act = (C_safe / (C_safe + p[1])) * np.exp(-C_safe / p[2])
    
        # Gradient sensitivity: saturates with relative gradient G/C
        rel_grad = G / C_safe
        grad_sat = 1 - np.exp(-rel_grad * p[3])
    
        cei = p[0] * act * grad_sat
        return np.clip(cei, -0.995, 0.995)

    return model(C, G, p)


MODELS = {0: split_0, 1: split_1, 2: split_2, 3: split_3, 4: split_4, 5: split_5, 6: split_6, 7: split_7, 8: split_8, 9: split_9, 10: split_10, 11: split_11, 12: split_12, 13: split_13, 14: split_14, 15: split_15, 16: split_16, 17: split_17, 18: split_18, 19: split_19, 20: split_20, 21: split_21, 22: split_22, 23: split_23, 24: split_24, 25: split_25, 26: split_26, 27: split_27, 28: split_28, 29: split_29}


def clip(cei):
    """As the search scored it."""
    return np.clip(cei, -0.995, 0.995)


RAW_REPLIES = {
    0: 'The data show that the maximum steering response (CEI) peaks at intermediate concentrations (~10-50 nM) and decays at both low and high C, while scaling with the fractional gradient G/C; I model this as a Hill-saturation onset divided by a linear decay term, multiplied by a saturating function of the relative gradient.\n\n```python\nN_PARAMS = 4\nPARAM_INIT = [0.6, 10.0, 500.0, 0.02]\n\ndef model(C, G, p):\n    safe_C = np.maximum(C, 1e-6)\n    rel_grad = G / safe_C\n    # Concentration-dependent ceiling: rises with C (Hill), falls at high C (linear decay)\n    ceiling = p[0] * (C**2 / (C**2 + p[1]**2)) / (1 + C / p[2])\n    # Saturating response to relative gradient\n    steer = 1 - np.exp(-rel_grad / p[3])\n    cei = ceiling * steer\n    return np.clip(cei, -0.995, 0.995)\n```',
    1: "The data show that chemotactic efficiency peaks at intermediate concentrations (around 10-100 nM) and declines sharply at high concentrations, while the response to the gradient is linear at low relative strengths but saturates at high strengths. I'll use a simple multiplicative model with a Hill-like activation for concentration sensitivity and a linear-to-saturating response for the gradient signal.\n\n```python\nN_PARAMS = 4\nPARAM_INIT = [10.0, 100.0, 1.0, 0.8]\n\ndef model(C, G, p):\n    C_safe = np.maximum(C, 1e-6)\n    \n    # Concentration sensitivity: rises then falls (bell-shaped in log-C)\n    # Using a simple ratio: C^2 / ((C + K_act)^2 * (1 + (C/K_des)^2))\n    act = (C_safe / (C_safe + p[0])) ** 2\n    des = 1.0 / (1.0 + (C_safe / p[1]) ** 2)\n    sens = act * des\n    \n    # Gradient response: linear at low G/C, saturating at high G/C\n    rel_grad = G / (C_safe + 1.0)  # Add small constant for stability at C=0\n    grad_resp = rel_grad / (rel_grad + p[2])\n    \n    cei = p[3] * grad_resp * sens\n    \n    return np.clip(cei, -0.995, 0.995)\n```",
    2: "The data reveals a strong, non-monotonic sensitivity to absolute concentration (peaking at low/mid C) and a linear response to the fractional gradient $G/C$ in that range, but the previous models' exponential decay term was too aggressive, causing under-prediction at high concentrations where the signal should persist or decay more slowly. I will replace the hard exponential inhibition with a softer Hill-type saturation for the activation gate and a gentler power-law or inverse-linear decay for the high-C desensitization, while keeping the saturating gradient response simple.\n\n```python\nN_PARAMS = 4\nPARAM_INIT = [100.0, 2.0, 50000.0, 50.0]\n\ndef model(C, G, p):\n    C_safe = np.maximum(C, 1e-9)\n    \n    # Fractional gradient sensed: d ln C / dx ~ G / C\n    frac = G / C_safe\n    \n    # Saturating steering signal from fractional gradient\n    # Linear for small frac, saturates for large frac\n    signal = 1 - np.exp(-p[3] * frac)\n    \n    # Sensitivity window: \n    # Activation: Hill function C/(K+C)^n, ensuring 0 at C=0\n    activation = (C_safe / (p[0] + C_safe)) ** p[1]\n    \n    # Inhibition: Soft decay at high C using inverse linear or power law\n    # Using 1 / (1 + C/K_high) which is smoother than exp and allows fitting\n    # Or simply a power law decay: (K_high / (K_high + C))^m\n    # Let's use a simple rational decay: K_high / (K_high + C)\n    inhibition = p[2] / (p[2] + C_safe)\n    \n    cei = signal * activation * inhibition\n    \n    return np.clip(cei, -0.995, 0.995)\n```",
    3: 'The key mechanism is that Dicty cells sense the *relative* gradient (G/C) to steer, but absolute cAMP concentration modulates motility via a bell-shaped activation/desensitization curve; I model CEI as this bell-shaped C-gate multiplied by a saturating function of G/C.\n\n```python\nN_PARAMS = 4\nPARAM_INIT = [0.5, 10.0, 1e4, 200.0]\n\ndef model(C, G, p):\n    Cs = np.maximum(C, 1e-8)\n    # Bell-shaped C-dependence: low-C activation gate times high-C desensitization\n    gate = Cs / (Cs + p[1]) * np.exp(-Cs / p[2])\n    # Saturating response to relative gradient (G/C)\n    sig = 1.0 - np.exp(-p[3] * G / Cs)\n    return np.clip(p[0] * gate * sig, -0.995, 0.995)\n```',
    4: 'The data shows a "blind" zone at high concentrations (C > ~10^4 nM) where CEI collapses toward 0 despite large gradients, which the previous log-Gaussian models fail to capture; I switch to a sigmoidal sensitivity window in log-C that hard-suppresses steering at both very low and very high cAMP levels.\n\n```python\nN_PARAMS = 5\nPARAM_INIT = [0.5, 6.0, 2.0, 8.0, 0.003]\n\ndef model(C, G, p):\n    C_safe = np.maximum(C, 1e-9)\n    log_c = np.log(C_safe)\n    \n    # Sigmoidal sensitivity window: suppresses steering at very low and very high C\n    sens_low = 1 / (1 + np.exp(-(log_c - p[1]) / p[2]))\n    sens_high = 1 / (1 + np.exp((log_c - p[3]) / p[2]))\n    sens = sens_low * sens_high\n    \n    # Saturating response to relative gradient (G/C)\n    rel_grad = G / C_safe\n    resp = p[0] * (1 - np.exp(-rel_grad / p[4]))\n    \n    cei = resp * sens\n    return np.clip(cei, -0.995, 0.995)\n```',
    5: "The data shows a bell-shaped dependence on concentration $C$ (peaking around 10-50 nM and declining at high C) and a saturating response to the relative gradient $G/C$. I'll use a Hill function for activation, exponential decay for inhibition, and a simple saturation for the gradient.\n\n```python\nN_PARAMS = 4\nPARAM_INIT = [0.5, 20.0, 1000.0, 10.0]\n\ndef model(C, G, p):\n    C_safe = np.maximum(C, 1e-9)\n    r = G / C_safe\n    # Saturating steering response\n    steer = 1.0 - np.exp(-r * p[3])\n    # Bell-shaped competence: Hill activation * exponential inhibition\n    act = (C_safe / p[1])**2 / (1 + (C_safe / p[1])**2)\n    inh = np.exp(-C_safe / p[2])\n    cei = p[0] * steer * act * inh\n    return np.clip(cei, -0.995, 0.995)\n```",
    6: 'The data shows a sharp drop in chemotactic efficiency at high concentrations (C > 10^4 nM), which the previous Gaussian and exponential models failed to capture sharply enough, while also needing a robust signal-to-noise ratio term that handles C=0. I propose a model where the steering capability is gated by a Hill function inhibition term `1/(1+(C/K)^n)` multiplied by a saturating response to the relative gradient `G/C`, using a small constant in the denominator of the relative gradient to avoid division by zero and provide baseline sensitivity.\n\n```python\nN_PARAMS = 4\nPARAM_INIT = [0.5, 1e-3, 2.0, 1e4]\n\ndef model(C, G, p):\n    C_safe = np.maximum(C, 1e-9)\n    r = G / (C_safe + p[1])\n    steer = r / (p[2] + r)\n    gate = 1.0 / (1.0 + (C_safe / p[3]) ** 2.0)\n    cei = p[0] * steer * gate\n    return np.clip(cei, -0.995, 0.995)\n```',
    7: 'The data shows that chemotactic efficiency peaks at intermediate concentrations and declines at both low (insufficient signal) and high (receptor saturation/desensitization) levels, while gradient sensing saturates. A simple multiplicative model with a Hill activation function for concentration dependence and a hyperbolic saturation for the relative gradient captures this mechanism with minimal parameters.\n\n```python\nN_PARAMS = 4\nPARAM_INIT = [0.5, 10.0, 1e4, 0.01]\n\ndef model(C, G, p):\n    Cs = np.maximum(C, 1e-6)\n    relG = G / Cs\n    # Concentration response: Hill activation (n=2) times exponential decay at high C\n    conc_resp = (Cs**2 / (Cs**2 + p[1]**2)) * np.exp(-Cs / p[2])\n    # Gradient sensing: hyperbolic saturation of relative gradient\n    grad_sens = relG / (p[3] + relG)\n    cei = p[0] * conc_resp * grad_sens\n    return np.clip(cei, -0.995, 0.995)\n```',
    8: 'The data shows that chemotactic efficiency is governed by the relative gradient (G/C) but is strongly suppressed at high absolute concentrations (desensitization), with an optimal response window. I model this as a product of a saturating activation function (Hill-like) and an exponential desensitization term, driven by the relative gradient.\n\n```python\nN_PARAMS = 4\nPARAM_INIT = [0.5, 10.0, 30000.0, 300.0]\n\ndef model(C, G, p):\n    c_safe = np.maximum(C, 1e-9)\n    # Activation: Hill function rising with C (n=1 for simplicity/interpretability)\n    act = c_safe / (c_safe + p[1])\n    # Desensitization: Exponential decay at high C\n    desens = np.exp(-c_safe / p[2])\n    # Relative gradient sensing: Saturating response to G/C\n    grad_resp = np.tanh(p[3] * G / c_safe)\n    \n    cei = p[0] * act * desens * grad_resp\n    return np.clip(cei, -0.995, 0.995)\n```',
    9: 'The data show a strong non-monotonic concentration response (peaking at mid-range, ~10-100 nM, and dropping at high C) combined with a gradient response that saturates but doesn\'t depend on absolute G alone. The previous models used `exp(-C/p)` for decay, which is too slow/linear in log-space; a rational function or a sharper Hill-like decay might better capture the rapid drop-off at high concentrations without overfitting. I will use a "bell-shaped" sensitivity function based on a product of activation and inhibition terms that are both rational (Hill-like), allowing for a sharper peak and faster decay than exponential.\n\n```python\nN_PARAMS = 4\nPARAM_INIT = [0.5, 10.0, 100.0, 0.01]\n\ndef model(C, G, p):\n    C_safe = np.maximum(C, 1e-10)\n    \n    # Sensitivity: Activation (Hill n=2) * Inhibition (Hill n=2)\n    # This creates a sharp peak around geometric mean of p[1] and p[2]\n    act = (C_safe / p[1]) ** 2\n    inh = (C_safe / p[2]) ** 2\n    sens = act / ((act + 1.0) * (inh + 1.0))\n    \n    # Gradient steering: Saturating response to relative gradient\n    rel_grad = G / C_safe\n    steer = rel_grad / (rel_grad + p[3])\n    \n    cei = p[0] * steer * sens\n    return np.clip(cei, -0.995, 0.995)\n```',
    10: "The data shows a non-monotonic response to absolute concentration (peaking at intermediate C, ~10^3-10^4 nM) and a saturating response to the relative gradient (G/C). The previous models used a Gaussian in log-C for sensitivity, which is flexible but less mechanistically grounded than a bell-shaped curve arising from activation at low C and desensitization/adaptation at high C. I will model the cell's internal state as proportional to $C/(K_1+C)$ (activation) multiplied by $K_2/(K_2+C)$ (desensitization), creating a peak at $C=\\sqrt{K_1 K_2}$. The steering efficiency then scales with this sensitivity and a Hill function of the relative gradient $r=G/C$.\n\n```python\nN_PARAMS = 4\nPARAM_INIT = [0.5, 10.0, 1e4, 0.01]\n\ndef model(C, G, p):\n    c_safe = np.maximum(C, 1e-6)\n    g_safe = np.maximum(G, 1e-9)\n    \n    # Sensitivity: Activation * Desensitization\n    # Act ~ C / (K1 + C), Deact ~ K2 / (K2 + C)\n    act = c_safe / (p[1] + c_safe)\n    deact = p[2] / (p[2] + c_safe)\n    sens = act * deact\n    \n    # Gradient Response: Hill function of relative gradient r = G/C\n    r = g_safe / c_safe\n    grad_resp = r**2 / (r**2 + p[3]**2)\n    \n    cei = p[0] * sens * grad_resp\n    return np.clip(cei, -0.995, 0.995)\n```",
    11: 'The data shows a biphasic concentration response (activation then desensitization) and a saturating gradient response; I model this as a product of a Hill-type activation, a hyperbolic inhibition (desensitization), and a saturating relative-gradient drive, using 3 parameters to keep it simple.\n\n```python\nN_PARAMS = 3\nPARAM_INIT = [0.5, 10.0, 1e4]\n\ndef model(C, G, p):\n    c_safe = np.maximum(C, 1e-9)\n    r = G / c_safe\n    act = (c_safe / (c_safe + p[1])) ** 2\n    inh = 1.0 / (1.0 + (c_safe / p[2]) ** 2)\n    resp = r / (r + 0.0025)\n    cei = p[0] * act * inh * resp\n    return np.clip(cei, -0.995, 0.995)\n```',
    12: 'The data indicates a bell-shaped response to absolute concentration (activation at low C, desensitization at high C) multiplied by a saturating response to the relative gradient ($G/C$). I will use a Hill function for activation and an inverse power law for desensitization to capture this non-symmetric gating with fewer parameters than a double-sigmoid.\n\n```python\nN_PARAMS = 4\nPARAM_INIT = [0.5, 10.0, 1e4, 1e-3]\n\ndef model(C, G, p):\n    # Relative gradient sensing\n    rel_grad = G / np.maximum(C, 1e-6)\n    \n    # Saturating response to relative gradient (Michaelis-Menten)\n    resp = p[0] * rel_grad / (p[3] + rel_grad)\n    \n    # Concentration gating: Bell shape in log-space or power-law\n    # Activation: Hill function (n=2) rising from 0\n    act = (C**2) / (p[1]**2 + C**2)\n    \n    # Desensitization: Inverse power law falling at high C\n    desens = 1.0 / (1.0 + (C / p[2])**2)\n    \n    cei = resp * act * desens\n    return np.clip(cei, -0.995, 0.995)\n```',
    13: 'The data shows that chemotactic efficiency peaks at intermediate concentrations and decays at high C, while sensitivity to the gradient scales with the relative gradient (G/C). I model this as a product of a saturating activation term for C and a desensitization term, multiplied by a saturating response to the relative gradient.\n\n```python\nN_PARAMS = 4\nPARAM_INIT = [0.5, 100.0, 10000.0, 10.0]\n\ndef model(C, G, p):\n    c_safe = np.maximum(C, 1e-6)\n    rel_g = G / c_safe\n    \n    # Activation: rises with C, saturates\n    act = c_safe / (p[1] + c_safe)\n    \n    # Desensitization: falls at high C\n    desens = 1 / (1 + (c_safe / p[2])**2)\n    \n    # Gradient response: saturates with relative gradient strength\n    grad_resp = 1 - np.exp(-rel_g * p[3])\n    \n    cei = p[0] * act * desens * grad_resp\n    return np.clip(cei, -0.995, 0.995)\n```',
    14: 'The data shows a clear "bell-shaped" concentration window (activation at low C, inhibition at high C) and a saturating response to the relative gradient (G/C). I will use a single Hill function with an exponent of 2 for the concentration factor to capture this window more sharply than the previous models, while keeping the simple exponential saturation for the gradient sensing.\n\n```python\nN_PARAMS = 4\nPARAM_INIT = [0.5, 10.0, 1e4, 100.0]\n\ndef model(C, G, p):\n    C_safe = np.maximum(C, 1e-9)\n    # Bell-shaped concentration window: activation at low C, inhibition at high C\n    conc_factor = (C_safe / (C_safe + p[1])) ** 2 / (1 + (C_safe / p[2]) ** 2)\n    # Saturating sensing of relative gradient\n    grad_sat = 1 - np.exp(-p[3] * G / C_safe)\n    cei = p[0] * conc_factor * grad_sat\n    return np.clip(cei, -0.995, 0.995)\n```',
    15: 'The data shows a strong non-monotonic response to concentration (peaking around 10-50 nM and dropping at high C) combined with a saturating gradient response; I model this as a Hill activation for low-C sensitivity multiplied by an exponential desensitization for high-C, scaled by a saturating relative gradient term.\n\n```python\nN_PARAMS = 4\nPARAM_INIT = [0.8, 10.0, 1e4, 100.0]\n\ndef model(C, G, p):\n    A, K_act, K_des, k_grad = p\n    c_safe = np.maximum(C, 1e-9)\n    \n    # Sensitivity: rises with C (Hill n=2), falls with C (exponential decay)\n    sens = (c_safe**2 / (K_act**2 + c_safe**2)) * np.exp(-c_safe / K_des)\n    \n    # Gradient sensing: saturates with relative gradient magnitude\n    rel_grad = G / c_safe\n    grad_resp = rel_grad / (k_grad + rel_grad)\n    \n    cei = A * sens * grad_resp\n    return np.clip(cei, -0.995, 0.995)\n```',
    16: 'The previous models over-predict CEI at high concentrations (e.g., C~10^5, G=1000: pred 0.046 vs obs 0.025) and under-predict at intermediate ranges, suggesting the "desensitization" is too weak or the activation threshold is misaligned. I will replace the product of Hill functions with a single rational function `C / (K + C)` for activation (which naturally saturates to 1) and keep the inverse linear desensitization `1/(1+C/K_d)`, effectively creating a bell-shaped response in C that peaks earlier and decays faster than the previous power-law combinations. This reduces node count and improves generalization by enforcing a biologically plausible unimodal sensitivity curve.\n\n```python\nN_PARAMS = 4\nPARAM_INIT = [0.5, 10.0, 1e4, 0.01]\n\ndef model(C, G, p):\n    c_safe = np.maximum(C, 1e-9)\n    rel_grad = G / c_safe\n    \n    # Activation: simple hyperbolic saturation (Hill n=1)\n    act = c_safe / (c_safe + p[1])\n    \n    # Desensitization: inverse linear (receptor saturation)\n    desens = 1.0 / (1.0 + c_safe / p[2])\n    \n    # Steering: Saturating response to relative gradient\n    steer = np.tanh(rel_grad / p[3])\n    \n    cei = p[0] * act * desens * steer\n    return np.clip(cei, -0.995, 0.995)\n```',
    17: "The data shows a strong non-monotonic response to absolute concentration (activation at low C, desensitization at high C) and a saturating response to the relative gradient $G/C$. I propose a mechanistic model where the cell's ability to sense the gradient is limited by receptor occupancy (Hill activation) and suppressed by saturation/desensitization (inverse Hill), multiplied by a logistic response to the relative gradient signal.\n\n```python\nN_PARAMS = 5\nPARAM_INIT = [0.8, 10.0, 2.0, 10000.0, 2.0]\n\ndef model(C, G, p):\n    C_safe = np.maximum(C, 1e-6)\n    # Activation: Receptor occupancy (Hill n=2)\n    act = C_safe**2 / (C_safe**2 + p[1]**2)\n    # Inhibition: Desensitization at high concentrations (Hill n=p[4])\n    inh = 1.0 / (1.0 + (C_safe / p[3])**p[4])\n    # Gradient sensing: Logistic response to relative gradient G/C\n    rel_grad = G / C_safe\n    grad_resp = 1.0 / (1.0 + np.exp(-p[2] * rel_grad)) - 0.5\n    \n    cei = p[0] * act * inh * grad_resp\n    return np.clip(cei, -0.995, 0.995)\n```",
    18: "The data suggests a mechanistic limit where the cell's ability to sense the gradient is constrained by receptor occupancy (saturating at high C) and signal-to-noise ratio (G/C). A Hill function for relative gradient sensitivity multiplied by a saturating activation term captures the rise at low C and decay at high C without arbitrary log-normal widths.\n\n```python\nN_PARAMS = 4\nPARAM_INIT = [0.5, 1.0, 100.0, 1000.0]\n\ndef model(C, G, p):\n    C_safe = np.maximum(C, 1e-6)\n    \n    # Relative gradient: signal-to-noise ratio\n    rel_g = G / C_safe\n    \n    # Saturating response to relative gradient (Hill n=2)\n    # p[1] is the half-saturation constant for G/C\n    sat = (rel_g / p[1]) ** 2 / (1.0 + (rel_g / p[1]) ** 2)\n    \n    # Concentration sensitivity: Saturating activation with desensitization\n    # Rises as C/(C+K_act), falls as (K_des/(C+K_des))^gamma\n    # Here we use a simple ratio that peaks and decays: \n    # h(C) = (C / (C + K1)) * (K2 / (C + K2))\n    # This creates a peak around sqrt(K1*K2) and decays as 1/C at high C.\n    act = C_safe / (C_safe + p[2])\n    des = p[3] / (C_safe + p[3])\n    \n    cei = p[0] * sat * act * des\n    return np.clip(cei, -0.995, 0.995)\n```",
    19: 'The data shows a biphasic concentration response (a "window" peaking at intermediate C) and gradient saturation. I model this as the product of a Hill-like activation function for concentration and a saturating response to the relative gradient, which is mechanistically consistent with receptor binding dynamics and more parsimonious than a Gaussian in log-space.\n\n```python\nN_PARAMS = 4\nPARAM_INIT = [0.5, 100.0, 5000.0, 0.01]\n\ndef model(C, G, p):\n    # Concentration window: rises with C, falls off at high C (Hill-like / Michaelis-Menten ratio)\n    conc_factor = (C / (C + p[1])) * (p[2] / (C + p[2]))\n    \n    # Gradient response: saturates with relative gradient G/C\n    C_safe = np.maximum(C, 1e-9)\n    rel_grad = G / C_safe\n    grad_factor = 1.0 - np.exp(-rel_grad / p[3])\n    \n    cei = p[0] * conc_factor * grad_factor\n    return np.clip(cei, -0.995, 0.995)\n```',
    20: 'The data shows that chemotactic efficiency saturates with absolute concentration C (not just relative gradient G/C) and decays at very high C, suggesting a bell-shaped response to the absolute signal strength. I model CEI as the product of a Hill activation for low C, an exponential decay for high C (desensitization), and a linear response to the relative gradient G/C that is normalized by the effective signal-to-noise ratio or simply bounded.\n\n```python\nN_PARAMS = 4\nPARAM_INIT = [0.8, 10.0, 20000.0, 0.01]\n\ndef model(C, G, p):\n    c_safe = np.maximum(C, 1e-6)\n    \n    # Bell-shaped response to absolute concentration:\n    # Rises via Hill function (activation), falls via exponential (desensitization)\n    act = (c_safe / p[1]) ** 2 / ((c_safe / p[1]) ** 2 + 1)\n    inhib = np.exp(-c_safe / p[2])\n    \n    # Steering depends on relative gradient G/C, but scaled by the active state\n    # At low C, noise dominates; at high C, saturation limits steering.\n    # Simple linear scaling of relative gradient, clipped implicitly by clip below.\n    # We use a soft saturation to avoid extreme values if G is large relative to C.\n    rel_grad = G / c_safe\n    steer = rel_grad / (rel_grad + p[3])\n    \n    cei = p[0] * act * inhib * steer\n    \n    return np.clip(cei, -0.995, 0.995)\n```',
    21: 'The data shows chemotactic efficiency peaks at intermediate concentrations and decays at high C, while scaling with the relative gradient (G/C); I model this as a saturating response to G/C modulated by a Hill activation / hyperbolic inactivation term for C.\n\n```python\nN_PARAMS = 4\nPARAM_INIT = [0.5, 10.0, 1e4, 100.0]\n\ndef model(C, G, p):\n    Cs = np.maximum(C, 1e-6)\n    sens = (Cs / (Cs + p[1])) * (p[2] / (Cs + p[2]))\n    cei = p[0] * sens * np.tanh(p[3] * G / Cs)\n    return np.clip(cei, -0.995, 0.995)\n```',
    22: 'The data shows a clear "inverted-U" response to concentration (activation at low C, desensitization at high C) and a saturating response to the fractional gradient (G/C), suggesting a receptor-ligand binding model where sensing efficiency is proportional to occupancy but signal transduction saturates.\n\n```python\nN_PARAMS = 4\nPARAM_INIT = [0.5, 10.0, 1e4, 0.01]\n\ndef model(C, G, p):\n    C_safe = np.maximum(C, 1e-9)\n    frac_grad = G / C_safe\n    steer = 1.0 - np.exp(-frac_grad / p[3])\n    activation = C_safe / (C_safe + p[1])\n    desensitization = 1.0 / (1.0 + (C_safe / p[2]) ** 2)\n    cei = p[0] * steer * activation * desensitization\n    return np.clip(cei, -0.995, 0.995)\n```',
    23: 'The data show a clear biphasic concentration response (activation at low C, desensitization at high C) that peaks around 100-500 nM, and a saturating gradient response. I will model this as a product of a Hill-function activation, a hyperbolic desensitization, and an exponential saturation of the relative gradient, using 4 parameters to balance flexibility and penalty.\n\n```python\nN_PARAMS = 4\nPARAM_INIT = [100.0, 500.0, 0.1, 0.8]\n\ndef model(C, G, p):\n    c_safe = np.maximum(C, 1e-6)\n    \n    # Activation: increases with C, saturates at high C (Hill-like, n=1 for simplicity)\n    act = c_safe / (c_safe + p[0])\n    \n    # Desensitization: decreases with C, becomes negligible at very high C\n    desens = 1.0 / (1.0 + c_safe / p[1])\n    \n    # Gradient response: saturates as relative gradient increases\n    rel_grad = G / c_safe\n    grad_sat = 1.0 - np.exp(-rel_grad / p[2])\n    \n    cei = p[3] * act * desens * grad_sat\n    return np.clip(cei, -0.995, 0.995)\n```',
    24: "The data indicates a simple multiplicative mechanism: the cell's sensitivity is gated by absolute concentration (rising from 0, peaking at ~100 nM, and desensitizing above ~1000 nM) and driven by the relative gradient $G/C$ (saturating). I will model this as a product of a Hill activation term, an inverse Hill desensitization term, and a saturating exponential response to the relative gradient.\n\n```python\nN_PARAMS = 4\nPARAM_INIT = [0.5, 50.0, 1000.0, 50.0]\n\ndef model(C, G, p):\n    c_safe = np.maximum(C, 1e-9)\n    \n    # Activation: Rises with C (Hill function, K_act ~ threshold)\n    act = (c_safe / p[1]) ** 2 / ((c_safe / p[1]) ** 2 + 1.0)\n    \n    # Desensitization: Falls with C (Inverse Hill, K_des ~ half-max suppression)\n    desens = 1.0 / (1.0 + (c_safe / p[2]) ** 2)\n    \n    # Gradient sensing: Saturates with relative gradient G/C\n    rel_grad = G / c_safe\n    grad_sat = 1.0 - np.exp(-rel_grad * p[3])\n    \n    cei = p[0] * act * desens * grad_sat\n    return np.clip(cei, -0.995, 0.995)\n```",
    25: 'The previous models over-predict CEI at high concentrations (e.g., C~10k-50k, G=2.5-15) and under-predict at intermediate concentrations (C~100-300, G=0.1-0.25). This suggests the desensitization is too weak or the activation curve is mismatched. I will replace the exponential decay with a Hill function for desensitization to better capture the sharp drop-off at high C, and adjust the relative gradient denominator to use a larger effective half-saturation constant to reduce the predicted response in the mid-range where it was previously too high.\n\n```python\nN_PARAMS = 4\nPARAM_INIT = [0.6, 10.0, 1000.0, 50.0]\n\ndef model(C, G, p):\n    A, C_act, C_dec, k = p\n    C_safe = np.maximum(C, 1e-9)\n    \n    # Activation: Hill function (n=2)\n    act = (C_safe / C_act) ** 2 / ((C_safe / C_act) ** 2 + 1.0)\n    \n    # Desensitization: Inverse Hill function (sharp drop at high C)\n    sens = 1.0 / (1.0 + (C_safe / C_dec) ** 2)\n    \n    # Gradient sensing: Saturating linear response\n    rel_grad = G / (C_safe + C_act)\n    resp = 1.0 - np.exp(-k * rel_grad)\n    \n    cei = A * act * sens * resp\n    return np.clip(cei, -0.995, 0.995)\n```',
    26: 'The data shows a "Goldilocks" zone where chemotaxis is strongest at intermediate concentrations (~100-1000 nM) and weakens at both low (insufficient signal) and high (desensitization/saturation) levels. I model this as a sensitivity factor that rises with C then falls, multiplied by a saturating response to the *relative* gradient (G/C), which captures the fact that cells respond to fractional changes in concentration rather than absolute differences.\n\n```python\nN_PARAMS = 4\nPARAM_INIT = [0.5, 10.0, 1000.0, 0.01]\n\ndef model(C, G, p):\n    c_safe = np.maximum(C, 1e-9)\n    # Sensitivity: Hill activation / Hill inhibition (peaks between p[1] and p[2])\n    sens = (c_safe / (c_safe + p[1])) ** 2.0 / (1.0 + (c_safe / p[2]) ** 2.0)\n    # Relative gradient saturation\n    r = G / c_safe\n    sat = r / (r + p[3])\n    cei = p[0] * sens * sat\n    return np.clip(cei, -0.995, 0.995)\n```',
    27: 'The data indicates a biphasic concentration response (activation at low C, inhibition at high C) modulating a saturating relative-gradient response; I model this as a Hill activation term multiplied by a hyperbolic inhibition term acting on the log-gradient saturation.\n\n```python\nN_PARAMS = 4\nPARAM_INIT = [0.8, 10.0, 10000.0, 0.01]\n\ndef model(C, G, p):\n    c_safe = np.maximum(C, 1e-6)\n    act = c_safe / (c_safe + p[1])\n    inh = p[2] / (p[2] + c_safe)\n    rel_grad = G / c_safe\n    sat = 1.0 - np.exp(-rel_grad / p[3])\n    cei = p[0] * act * inh * sat\n    return np.clip(cei, -0.995, 0.995)\n```',
    28: 'The data shows a non-monotonic response to concentration (activation at low C, desensitization at high C) and a saturating response to the relative gradient G/C. I will model this as a product of a Hill-type activation term, an exponential inhibition term, and a hyperbolic saturation of the relative gradient, which captures the mechanistic limit where cells stop sensing the gradient once cAMP receptors are saturated by high background concentrations.\n\n```python\nN_PARAMS = 4\nPARAM_INIT = [0.8, 10.0, 1e4, 0.01]\n\ndef model(C, G, p):\n    eps = 1e-9\n    c_safe = np.maximum(C, eps)\n    \n    # Activation: rises with C (Hill-like)\n    act = c_safe / (c_safe + p[1])\n    \n    # Inhibition: falls with C (desensitization)\n    inh = np.exp(-c_safe / p[2])\n    \n    # Drive: saturating response to relative gradient G/C\n    r = G / c_safe\n    drive = r / (r + p[3])\n    \n    cei = p[0] * act * inh * drive\n    return np.clip(cei, -0.995, 0.995)\n```',
    29: 'The data show a non-monotonic response to concentration (peak ~50-100 nM, decline at high C) and a saturating response to the relative gradient G/C. I will use a Hill-like activation function for C that rises then falls (mimicking receptor saturation/desensitization) multiplied by a simple exponential saturation of the relative gradient.\n\n```python\nN_PARAMS = 4\nPARAM_INIT = [0.5, 10.0, 100.0, 100.0]\n\ndef model(C, G, p):\n    C_safe = np.maximum(C, 1e-6)\n    # Activation: rises with C, peaks, then decays (Hill-like with decay term)\n    # Using C/(C+K1) * exp(-C/K2) approximates the peak behavior\n    act = (C_safe / (C_safe + p[1])) * np.exp(-C_safe / p[2])\n    \n    # Gradient sensitivity: saturates with relative gradient G/C\n    rel_grad = G / C_safe\n    grad_sat = 1 - np.exp(-rel_grad * p[3])\n    \n    cei = p[0] * act * grad_sat\n    return np.clip(cei, -0.995, 0.995)\n```',
}
````
