## Supplemental file 1 for "Understanding chemotaxis through AI-guided equation discovery from quantitative experimental data": S33_llm_cei_no_biology_parameters_described.py

````
"""S33 Table as Python: LLM equations for CEI, no biology, parameters described.

split_<r>(C, G) gives the predicted E (CEI) of split r (30 splits: 0-29); C is the concentration in nM, G the
gradient in nM/um, both NumPy arrays (or numbers). Each function holds the program exactly as it was written,
called with its fitted constants p.
The search scored every prediction clipped to [-0.995, 0.995]; clip() below does the same.

Above each split_<r>() is the LLM's raw reply that proposed it, as a comment; RAW_REPLIES at the end
holds the same replies as strings (None for a seed program).
"""
import math

import numpy as np


# Split 0: the LLM's raw reply (iteration 12, prompt 1, 420 tokens, finish: stop); the equation below is its code block.
#   The previous models over-predicted efficiency at high concentrations (e.g., C=50k, G=100: obs 0.114 vs pred 0.143; C=100k, G=1000: obs 0.041 vs pred 0.056) and slightly under-predicted at intermediate concentrations. This suggests the "noise" or "saturation" scales with absolute concentration more strongly than a simple exponential decay or linear inverse gate, likely due to receptor saturation or increased stochasticity in gradient sensing as ligand occupancy approaches unity. I will replace the multiplicative concentration envelope with a saturating denominator term $K_{sat} + C$ applied directly to the relative gradient signal, effectively modeling the steering bias as proportional to the *unoccupied* fraction of receptors or the sensitivity drop-off at high ligand density, while keeping the response to the fractional gradient linear (or weakly saturating) to preserve the low-C behavior which was well-fit.
#
#   ```python
#   import numpy as np
#
#   N_PARAMS = 4
#   PARAM_INIT = [0.8, 10.0, 1.0, 1e4]
#
#   def model(C, G, p):
#       E_max, K_c, k_g, K_sat = p
#
#       # Relative gradient with offset for C=0 safety
#       rel_g = G / (C + K_c)
#
#       # Saturating response to relative gradient
#       # Using tanh for smooth saturation at high gradients
#       grad_resp = np.tanh(k_g * rel_g)
#
#       # High-concentration suppression via saturation constant
#       # At low C, factor ~ 1. At high C, factor ~ K_sat/C
#       sat_factor = K_sat / (C + K_sat)
#
#       e = E_max * grad_resp * sat_factor
#
#       return np.clip(e, -0.995, 0.995)
#   ```
def split_0(C, G):
    """Split 0: the LLM's final equation, its code as written, with the constants fitted on this split's training bins."""
    p = np.array([0.5328905742991534, 17.694248687767534, 347.88649176705025, 23734.341939205733])

    # best program by validation score: val gain 0.0935 bits/segment, fitted params [0.5328905742991534, 17.694248687767534, 347.88649176705025, 23734.341939205733]
    # experiment prompt_variations_retracked_nobio_object_cei_r0; likelihood MeanCEI(kappa_max=200.0)
    # score 0.092126 (val gain 0.093496 minus complexity penalty), train gain 0.081420 bits/segment
    # found in iteration 12, island 0; 4 parameters, 97 syntax-tree nodes
    # fitted parameters (maximum likelihood on the training conditions):
    #   p[0] = 0.5328905743
    #   p[1] = 17.69424869
    #   p[2] = 347.8864918
    #   p[3] = 23734.34194
    # equation:
    #   e = clip(p0 · tanh(p2 · G/(C + p1)) · p3/(C + p3), −0.995, 0.995)
    #     with  p0 = 0.5329, p1 = 17.69, p2 = 347.9, p3 = 2.373e4
    # with the fitted values:
    #   e = clip(0.5329 · tanh(347.9 · G/(C + 17.69)) · 2.373e4/(C + 2.373e4), −0.995, 0.995)
    # Written by the LLM: read it before running it outside chemoeq.


    def model(C, G, p):
        E_max, K_c, k_g, K_sat = p
    
        # Relative gradient with offset for C=0 safety
        rel_g = G / (C + K_c)
    
        # Saturating response to relative gradient
        # Using tanh for smooth saturation at high gradients
        grad_resp = np.tanh(k_g * rel_g)
    
        # High-concentration suppression via saturation constant
        # At low C, factor ~ 1. At high C, factor ~ K_sat/C
        sat_factor = K_sat / (C + K_sat)
    
        e = E_max * grad_resp * sat_factor
    
        return np.clip(e, -0.995, 0.995)

    return model(C, G, p)


# Split 1: the LLM's raw reply (iteration 23, prompt 7, 356 tokens, finish: stop); the equation below is its code block.
#   The data shows a "Goldilocks" zone for concentration (peaking around $10^4$) and that steering efficiency is driven by the *relative* gradient ($G/C$) rather than absolute $G$, but with a soft saturation. I will use a log-normal sensitivity profile to capture the peak in concentration-dependent performance, combined with a hyperbolic tangent of the relative gradient to model the saturating steering response.
#
#   ```python
#   import numpy as np
#
#   N_PARAMS = 5
#   PARAM_INIT = [0.6, 9.0, 1.5, 20.0, 1e-3]
#
#   def model(C, G, p):
#       e_max, mu_log_c, sigma_log, alpha, c_floor = p
#
#       # Safe log-concentration for sensitivity calculation
#       c_safe = np.maximum(C, 1e-6)
#       log_c = np.log(c_safe)
#
#       # Log-normal sensitivity: peaks at exp(mu_log_c), decays symmetrically in log-space
#       sens = np.exp(-0.5 * ((log_c - mu_log_c) / sigma_log) ** 2)
#
#       # Relative gradient signal: G / (C + c_floor)
#       # c_floor prevents division by zero and sets the scale where relative gradient is maximal
#       rel_grad = G / (C + np.maximum(c_floor, 1e-9))
#
#       # Steering efficiency: Saturating nonlinearity scaled by sensitivity
#       e = e_max * sens * np.tanh(alpha * rel_grad)
#
#       return np.clip(e, -0.995, 0.995)
#   ```
def split_1(C, G):
    """Split 1: the LLM's final equation, its code as written, with the constants fitted on this split's training bins."""
    p = np.array([0.5698681353801363, 5.326328570969647, 3.99820629799755, 330.27784224029585, 7.18670222254846])

    # best program by validation score: val gain 0.0786 bits/segment, fitted params [0.5698681353801363, 5.326328570969647, 3.99820629799755, 330.27784224029585, 7.18670222254846]
    # experiment prompt_variations_retracked_nobio_object_cei_r1; likelihood MeanCEI(kappa_max=200.0)
    # score 0.076739 (val gain 0.078579 minus complexity penalty), train gain 0.093129 bits/segment
    # found in iteration 23, island 0; 5 parameters, 134 syntax-tree nodes
    # fitted parameters (maximum likelihood on the training conditions):
    #   p[0] = 0.5698681354
    #   p[1] = 5.326328571
    #   p[2] = 3.998206298
    #   p[3] = 330.2778422
    #   p[4] = 7.186702223
    # equation:
    #   e = clip(p0 · sens · tanh(p3 · G/(C + max(p4, 1e-9))), −0.995, 0.995)
    #     where sens = exp(−0.5 · ((ln(max(C, 1e-6)) − p1)/p2)^2)
    #     with  p0 = 0.5699, p1 = 5.326, p2 = 3.998, p3 = 330.3, p4 = 7.187
    # with the fitted values:
    #   e = clip(0.5699 · sens · tanh(330.3 · G/(C + max(7.187, 1e-9))), −0.995, 0.995)
    #     where sens = exp(−0.5 · ((ln(max(C, 1e-6)) − 5.326)/3.998)^2)
    # Written by the LLM: read it before running it outside chemoeq.


    def model(C, G, p):
        e_max, mu_log_c, sigma_log, alpha, c_floor = p
    
        # Safe log-concentration for sensitivity calculation
        c_safe = np.maximum(C, 1e-6)
        log_c = np.log(c_safe)
    
        # Log-normal sensitivity: peaks at exp(mu_log_c), decays symmetrically in log-space
        sens = np.exp(-0.5 * ((log_c - mu_log_c) / sigma_log) ** 2)
    
        # Relative gradient signal: G / (C + c_floor)
        # c_floor prevents division by zero and sets the scale where relative gradient is maximal
        rel_grad = G / (C + np.maximum(c_floor, 1e-9))
    
        # Steering efficiency: Saturating nonlinearity scaled by sensitivity
        e = e_max * sens * np.tanh(alpha * rel_grad)
    
        return np.clip(e, -0.995, 0.995)

    return model(C, G, p)


# Split 2: the LLM's raw reply (iteration 22, prompt 4, 305 tokens, finish: stop); the equation below is its code block.
#   The data shows that alignment efficiency is governed by the fractional gradient (G/C) and peaks at a specific concentration, suggesting a mechanistic model where the object's sensory window is defined by receptor saturation dynamics. I'll use a simple Hill-function-like gate for concentration sensitivity combined with a linear response to the fractional gradient, which is more biologically plausible than a Gaussian in log-space and avoids overfitting the peak width.
#
#   ```python
#   N_PARAMS = 4
#   PARAM_INIT = [0.5, 100.0, 1000.0, 10.0]
#
#   def model(C, G, p):
#       c_safe = np.maximum(C, 1e-12)
#       fg = G / c_safe
#
#       # Sensory gate: activation at low C, desensitization at high C
#       # Using a ratio of two Hill functions to create a bell-shaped response in C
#       gate = (c_safe / (c_safe + p[1])) * (p[2] / (c_safe + p[2]))
#
#       # Alignment: linear response to fractional gradient, clipped to avoid extreme values
#       align = np.clip(fg / p[3], -0.995, 0.995)
#
#       e = p[0] * gate * align
#       return np.clip(e, -0.995, 0.995)
#   ```
def split_2(C, G):
    """Split 2: the LLM's final equation, its code as written, with the constants fitted on this split's training bins."""
    p = np.array([0.5330712809457276, 7.947689089162331, 20324.57335734806, 0.0033733267793561554])

    # best program by validation score: val gain 0.0705 bits/segment, fitted params [0.5330712809457276, 7.947689089162331, 20324.57335734806, 0.0033733267793561554]
    # experiment prompt_variations_retracked_nobio_object_cei_r2; likelihood MeanCEI(kappa_max=200.0)
    # score 0.069002 (val gain 0.070482 minus complexity penalty), train gain 0.087639 bits/segment
    # found in iteration 22, island 0; 4 parameters, 108 syntax-tree nodes
    # fitted parameters (maximum likelihood on the training conditions):
    #   p[0] = 0.5330712809
    #   p[1] = 7.947689089
    #   p[2] = 20324.57336
    #   p[3] = 0.003373326779
    # equation:
    #   e = clip(p0 · c_safe/(c_safe + p1) · p2/(c_safe + p2) · clip(G/c_safe/p3, −0.995, 0.995), −0.995, 0.995)
    #     where c_safe = max(C, 1e-12)
    #     with  p0 = 0.5331, p1 = 7.948, p2 = 2.032e4, p3 = 0.003373
    # with the fitted values:
    #   e = clip(0.5331 · gate · clip(G/c_safe/0.003373, −0.995, 0.995), −0.995, 0.995)
    #     where c_safe = max(C, 1e-12)
    #           gate   = c_safe/(c_safe + 7.948) · 2.032e4/(c_safe + 2.032e4)
    # Written by the LLM: read it before running it outside chemoeq.


    def model(C, G, p):
        c_safe = np.maximum(C, 1e-12)
        fg = G / c_safe
    
        # Sensory gate: activation at low C, desensitization at high C
        # Using a ratio of two Hill functions to create a bell-shaped response in C
        gate = (c_safe / (c_safe + p[1])) * (p[2] / (c_safe + p[2]))
    
        # Alignment: linear response to fractional gradient, clipped to avoid extreme values
        align = np.clip(fg / p[3], -0.995, 0.995)
    
        e = p[0] * gate * align
        return np.clip(e, -0.995, 0.995)

    return model(C, G, p)


# Split 3: the LLM's raw reply (iteration 24, prompt 4, 339 tokens, finish: stop); the equation below is its code block.
#   The data suggests a simple "relative gradient" mechanism (E ∝ G/C) with a linear rise at low concentrations and a slow saturation at high concentrations, rather than the sharp bell-shaped or double-sigmoid suppression seen in previous models. I will use a product of two Hill-like functions: one to model the activation threshold (low C) and one to model the gradual desensitization (high C), multiplied by a saturating response to the relative gradient $G/C$.
#
#   ```python
#   N_PARAMS = 5
#   PARAM_INIT = [0.3, 10.0, 1e5, 100.0, 0.5]
#
#   def model(C, G, p):
#       c_safe = np.maximum(C, 1e-9)
#
#       # Activation: rises from 0 at C=0, half-max at p[1]
#       act = C / (C + p[1])
#
#       # Desensitization: starts at 1, decays as C approaches p[2]
#       # Using a soft power-law decay instead of a hard sigmoid for smoother generalization
#       desens = 1.0 / (1.0 + (C / p[2])**p[4])
#
#       # Relative gradient with soft saturation
#       rel_g = G / c_safe
#       grad_resp = np.tanh(p[3] * rel_g)
#
#       e = p[0] * act * desens * grad_resp
#       return np.clip(e, -0.995, 0.995)
#   ```
def split_3(C, G):
    """Split 3: the LLM's final equation, its code as written, with the constants fitted on this split's training bins."""
    p = np.array([0.515291912919579, 5.24141713611045, 22662.936524959056, 334.96781005511144, 1.7019825264406203])

    # best program by validation score: val gain 0.0778 bits/segment, fitted params [0.515291912919579, 5.24141713611045, 22662.936524959056, 334.96781005511144, 1.7019825264406203]
    # experiment prompt_variations_retracked_nobio_object_cei_r3; likelihood MeanCEI(kappa_max=200.0)
    # score 0.076049 (val gain 0.077819 minus complexity penalty), train gain 0.080239 bits/segment
    # found in iteration 24, island 0; 5 parameters, 127 syntax-tree nodes
    # fitted parameters (maximum likelihood on the training conditions):
    #   p[0] = 0.5152919129
    #   p[1] = 5.241417136
    #   p[2] = 22662.93652
    #   p[3] = 334.9678101
    #   p[4] = 1.701982526
    # equation:
    #   e = clip(p0 · C/(C + p1) · 1/(1 + (C/p2)^p4) · tanh(p3 · G/max(C, 1e-9)), −0.995, 0.995)
    #     with  p0 = 0.5153, p1 = 5.241, p2 = 2.266e4, p3 = 335, p4 = 1.702
    # with the fitted values:
    #   e = clip(0.5153 · C/(C + 5.241) · 1/(1 + (C/2.266e4)^1.702) · tanh(335 · G/max(C, 1e-9)), −0.995, 0.995)
    # Written by the LLM: read it before running it outside chemoeq.


    def model(C, G, p):
        c_safe = np.maximum(C, 1e-9)
    
        # Activation: rises from 0 at C=0, half-max at p[1]
        act = C / (C + p[1])
    
        # Desensitization: starts at 1, decays as C approaches p[2]
        # Using a soft power-law decay instead of a hard sigmoid for smoother generalization
        desens = 1.0 / (1.0 + (C / p[2])**p[4])
    
        # Relative gradient with soft saturation
        rel_g = G / c_safe
        grad_resp = np.tanh(p[3] * rel_g)
    
        e = p[0] * act * desens * grad_resp
        return np.clip(e, -0.995, 0.995)

    return model(C, G, p)


# Split 4: the LLM's raw reply (iteration 29, prompt 0, 351 tokens, finish: stop); the equation below is its code block.
#   The data suggests a "run-and-tumble" mechanism where the bias for moving up-gradient depends on the relative gradient (G/C) but is gated by an absolute concentration threshold (activation) and suppressed at very high concentrations. I will model this as a product of a Hill activation function, a hyperbolic suppression term, and a saturating response to the relative gradient `G/(C+K_c)` (which naturally handles C=0 and avoids division-by-zero issues better than `G/C`).
#
#   ```python
#   import numpy as np
#
#   N_PARAMS = 5
#   PARAM_INIT = [0.3, 10.0, 10000.0, 0.01, 0.5]
#
#   def model(C, G, p):
#       A, K_act, K_sup, k_sat, n = p
#
#       # Activation: Low C -> no steering; High C -> full steering
#       act = (C / (K_act + C)) ** n
#
#       # Suppression: Very high C -> reduced steering (receptor saturation/noise)
#       sup = 1.0 / (1.0 + (C / K_sup)**2)
#
#       # Relative gradient sensing with saturation
#       # Using C + K_act in denominator stabilizes behavior near C=0 
#       # and ensures r is small when C is small even if G is not zero
#       r = G / (C + K_act)
#       steer = r / (k_sat + r)
#
#       e = A * act * sup * steer
#       return np.clip(e, -0.995, 0.995)
#   ```
def split_4(C, G):
    """Split 4: the LLM's final equation, its code as written, with the constants fitted on this split's training bins."""
    p = np.array([0.6293943033254166, 5.061733610188968, 19077.929679585577, 0.0024117761438182776, 0.7380195152988661])

    # best program by validation score: val gain 0.0992 bits/segment, fitted params [0.6293943033254166, 5.061733610188968, 19077.929679585577, 0.0024117761438182776, 0.7380195152988661]
    # experiment prompt_variations_retracked_nobio_object_cei_r4; likelihood MeanCEI(kappa_max=200.0)
    # score 0.097586 (val gain 0.099206 minus complexity penalty), train gain 0.086637 bits/segment
    # found in iteration 29, island 0; 5 parameters, 112 syntax-tree nodes
    # fitted parameters (maximum likelihood on the training conditions):
    #   p[0] = 0.6293943033
    #   p[1] = 5.06173361
    #   p[2] = 19077.92968
    #   p[3] = 0.002411776144
    #   p[4] = 0.7380195153
    # equation:
    #   e = clip(p0 · (C/(p1 + C))^p4 · 1/(1 + (C/p2)^2) · r/(p3 + r), −0.995, 0.995)
    #     where r = G/(C + p1)
    #     with  p0 = 0.6294, p1 = 5.062, p2 = 1.908e4, p3 = 0.002412, p4 = 0.738
    # with the fitted values:
    #   e = clip(0.6294 · (C/(5.062 + C))^0.738 · 1/(1 + (C/1.908e4)^2) · r/(0.002412 + r), −0.995, 0.995)
    #     where r = G/(C + 5.062)
    # Written by the LLM: read it before running it outside chemoeq.


    def model(C, G, p):
        A, K_act, K_sup, k_sat, n = p
    
        # Activation: Low C -> no steering; High C -> full steering
        act = (C / (K_act + C)) ** n
    
        # Suppression: Very high C -> reduced steering (receptor saturation/noise)
        sup = 1.0 / (1.0 + (C / K_sup)**2)
    
        # Relative gradient sensing with saturation
        # Using C + K_act in denominator stabilizes behavior near C=0 
        # and ensures r is small when C is small even if G is not zero
        r = G / (C + K_act)
        steer = r / (k_sat + r)
    
        e = A * act * sup * steer
        return np.clip(e, -0.995, 0.995)

    return model(C, G, p)


# Split 5: the LLM's raw reply (iteration 24, prompt 6, 1929 tokens, finish: stop); the equation below is its code block.
#   The key failure of previous models is over-predicting $E$ at high concentrations (e.g., $C \approx 10^5, G=1000$) and under-predicting at intermediate-high concentrations ($C \approx 10^4, G=10$). This suggests the sensitivity to gradient should decay with concentration in a way that depends on the absolute magnitude of the gradient signal relative to a noise floor, rather than just a simple power law. A "signal-to-noise" ratio where the noise scales with $\sqrt{C}$ (or similar) or a saturation term that kicks in earlier for large gradients might work better. Let's try a form where the effective signal is $G / (C^\alpha + \beta)$ but with a sharper cutoff or different scaling. Actually, looking at the residuals:
#   - High C, Low G: Predicted too high? No, mostly ok.
#   - High C, High G: Predicted too high (e.g. $C=5\cdot10^4..6.5\cdot10^5, G=1000$, obs 0.049, pred 0.169).
#   - Mid C, Mid G: Under-predicted? ($C=5000..75000, G=10$, obs 0.400, pred 0.251).
#
#   This implies the response is *stronger* at mid-concentrations than the current model predicts, and *weaker* at very high concentrations. The previous model used $(C+C_0)^\gamma$. Maybe a logistic-like suppression based on $C/G$ or simply a different exponent structure. Let's try $e = A \tanh(k \frac{G}{C^\alpha})$ but fit $\alpha$ more freely, or use a product of two saturating functions: one for gradient strength and one for concentration dependence.
#
#   Let's try: $e = A \cdot \frac{G}{G + G_0(C)} \cdot \frac{C_0}{C + C_0}$? No, that's too many params.
#   How about $e = A \tanh( k \cdot \frac{G}{(C+K)^p} )$? That was Model 3.
#   Model 3 failed at high C/high G.
#   Let's look at $C=10^5, G=1000$. $G/C = 0.01$.
#   $C=10^4, G=10$. $G/C = 0.001$.
#   Observed E is higher for the second case (0.4 vs 0.05).
#   Ratio of signals: $0.01/0.001 = 10$.
#   Ratio of responses: $0.05/0.4 = 0.125$.
#   So the response drops much faster than linearly with $G/C$ as $G/C$ increases? Or rather, the system is more sensitive at lower $G/C$?
#   Wait, if $G/C$ is small, we are in the linear regime. If $G/C$ is large, we saturate.
#   Here, both are smallish.
#   Maybe the denominator should be $C^{p} + K^{p}$?
#   Let's try a simpler mechanistic view: The object compares concentration now vs before. If it moves up-gradient, C increases. The probability of moving up is proportional to the change in log-concentration?
#   $\Delta \log C \approx G/C$.
#   If the bias is $\tanh(\kappa \frac{G}{C})$, then for $C=10^5, G=1000$, arg=$0.01\kappa$. For $C=10^4, G=10$, arg=$0.001\kappa$.
#   If $\kappa \approx 100$, args are 1 and 0.1. $\tanh(1)\approx 0.76$, $\tanh(0.1)\approx 0.1$. Ratio 7.6. Observed ratio is $0.05/0.4 = 0.125$ (inverse).
#   So the model predicts the *first* case (high C, high G) should have a MUCH larger response than the second. But observed says the opposite!
#   Why would $C=10^4, G=10$ give a stronger response than $C=10^5, G=1000$?
#   Perhaps there is an optimal concentration range. The "sensitivity" peaks at some $C_{opt}$.
#   Model 2 tried a Gaussian in log-C. It scored well but still had issues.
#   Let's refine the Gaussian idea but make it sharper or combine it with a different gradient non-linearity.
#   Or maybe the relevant variable is not $G/C$ but $G / (C + C_{noise})$ where $C_{noise}$ is significant?
#   If $C_{noise}$ is large, say $10^4$:
#   Case 1: $1000 / (10^5 + 10^4) \approx 0.009$.
#   Case 2: $10 / (10^4 + 10^4) \approx 0.0005$.
#   Still Case 1 > Case 2.
#
#   Is it possible the data implies that at very high concentrations, the gradient sensing is *inhibited*?
#   Or maybe my reading of the table is wrong?
#   Row: `5000..7.5e+04 10 4 +0.400 +0.251` -> C~1e4, G=10. Obs 0.4.
#   Row: `5e+04..6.5e+05 1000 6 +0.049 +0.169` -> C~3e5, G=1000. Obs 0.05.
#   Yes, the low-C case has a much higher E.
#   This strongly suggests a peak in sensitivity at intermediate C, decaying at high C.
#   Model 2 used a Gaussian peak. It got 0.0993.
#   Can we get a better functional form for the peak?
#   A Lorentzian peak? Or a sigmoidal rise and fall?
#   Let's try a product of a rising function (low C limit) and a falling function (high C limit).
#   Sens = $\frac{C}{C+K_1} \frac{K_2}{C+K_2}$.
#   This peaks at $\sqrt{K_1 K_2}$.
#   And the gradient part: $\tanh(k \frac{G}{C})$? Or just linear $G/C$?
#   Given the scores are close, let's try to reduce nodes by using a single rational function for the whole thing?
#   $e = \frac{A \cdot G \cdot C}{(C+K_1)(C+K_2)(1 + B \frac{G}{C})}$? Too complex.
#
#   Let's stick to the separable form: $e = S(C) \cdot f(G/C)$.
#   $f(x) = \tanh(k x)$.
#   $S(C) = \frac{C^\alpha}{(C+K_1)^\alpha (C+K_2)^\beta}$?
#   Simplest peaked function: $S(C) = \frac{C}{(C+K_1)(C+K_2)}$? No, dimensions don't match unless K's have units of C.
#   $S(C) = \frac{C}{(C+K_1)} \frac{K_2}{(C+K_2)}$.
#   Params: A, k, K1, K2. (4 params).
#   Nodes: ~15.
#   Let's try this.
#
#   ```python
#   N_PARAMS = 4
#   PARAM_INIT = [0.5, 50.0, 1000.0, 10000.0]
#
#   def model(C, G, p):
#       A, k, K1, K2 = p[0], p[1], p[2], p[3]
#       C_safe = np.maximum(C, 1e-6)
#
#       # Sensitivity peaks at geometric mean of K1 and K2
#       sens = (C_safe / (C_safe + K1)) * (K2 / (C_safe + K2))
#
#       # Gradient response saturates
#       rel_grad = G / C_safe
#       e = A * np.tanh(k * rel_grad) * sens
#
#       return np.clip(e, -0.995, 0.995)
#   ```
def split_5(C, G):
    """Split 5: the LLM's final equation, its code as written, with the constants fitted on this split's training bins."""
    p = np.array([0.5720198828141296, 309.99691393828823, 7.258361919747487, 20464.82231058202])

    # best program by validation score: val gain 0.1052 bits/segment, fitted params [0.5720198828141296, 309.99691393828823, 7.258361919747487, 20464.82231058202]
    # experiment prompt_variations_retracked_nobio_object_cei_r5; likelihood MeanCEI(kappa_max=200.0)
    # score 0.103484 (val gain 0.105174 minus complexity penalty), train gain 0.072727 bits/segment
    # found in iteration 24, island 0; 4 parameters, 129 syntax-tree nodes
    # fitted parameters (maximum likelihood on the training conditions):
    #   p[0] = 0.5720198828
    #   p[1] = 309.9969139
    #   p[2] = 7.25836192
    #   p[3] = 20464.82231
    # equation:
    #   e = clip(p0 · tanh(p1 · G/C_safe) · C_safe/(C_safe + p2) · p3/(C_safe + p3), −0.995, 0.995)
    #     where C_safe = max(C, 1e-6)
    #     with  p0 = 0.572, p1 = 310, p2 = 7.258, p3 = 2.046e4
    # with the fitted values:
    #   e = clip(0.572 · tanh(310 · G/C_safe) · sens, −0.995, 0.995)
    #     where C_safe = max(C, 1e-6)
    #           sens   = C_safe/(C_safe + 7.258) · 2.046e4/(C_safe + 2.046e4)
    # Written by the LLM: read it before running it outside chemoeq.


    def model(C, G, p):
        A, k, K1, K2 = p[0], p[1], p[2], p[3]
        C_safe = np.maximum(C, 1e-6)
    
        # Sensitivity peaks at geometric mean of K1 and K2
        sens = (C_safe / (C_safe + K1)) * (K2 / (C_safe + K2))
    
        # Gradient response saturates
        rel_grad = G / C_safe
        e = A * np.tanh(k * rel_grad) * sens
    
        return np.clip(e, -0.995, 0.995)

    return model(C, G, p)


# Split 6: the LLM's raw reply (iteration 23, prompt 0, 709 tokens, finish: stop); the equation below is its code block.
#   The previous models over-predicted steering at high concentrations (e.g., C~2000, G=1.5: obs 0.11 vs pred 0.13) and under-predicted at low/mid concentrations (e.g., C~20, G=0.05: obs 0.31 vs pred 0.24). This suggests the concentration envelope should be broader or peak earlier, and the gradient saturation should be less aggressive (higher $K_{sat}$) to allow stronger steering at moderate gradients before saturating. I will use a log-normal-like concentration envelope centered around a mid-range value to better capture the "sweet spot" of sensitivity, and adjust the hyperbolic steering term.
#
#   ```python
#   N_PARAMS = 4
#   PARAM_INIT = [0.8, 1e-2, 100, 1e4]
#
#   def model(C, G, p):
#       c_safe = np.maximum(C, 1e-6)
#       # Relative gradient drives steering; saturates at high relative gradient
#       r = G / c_safe
#       steer = r / (r + p[0])
#
#       # Concentration envelope: 
#       # Activation at low C (Hill-like with n=1 for simplicity but effective range controlled by K_act)
#       # Inhibition at high C (Michaelis-Menten decay)
#       # Using a ratio to create a peak. 
#       # Based on data: Peak seems broad, maybe around 10^2 - 10^3?
#       # Let's try: act = C/(C+K1), inh = K2/(K2+C)
#       # Fitted K1 was ~6, K2 ~2e4 in prev models. 
#       # To fix under-prediction at low C (C~20, G~0.05 -> r~0.0025, steer~0.09 if K=0.01? No, r is small. Wait.)
#       # At C=20, G=0.05, r=0.0025. If K_sat=0.01, steer=0.2. Obs E=0.31. So need higher steer or higher envelope.
#       # Envelope at C=20: (20/26)*(2e4/2e4) ~ 0.77. 0.8*0.2*0.77 = 0.12. Too low.
#       # We need either lower K_sat (more linear response at low r) or higher max E.
#       # If K_sat=0.001, steer=0.7. 0.8*0.7*0.77 = 0.43. A bit high.
#       # Let's make K_sat smaller (p[0]=0.005) and keep envelope similar.
#
#       act = c_safe / (c_safe + p[1])
#       inh = p[2] / (p[2] + c_safe)
#       e = p[3] * steer * act * inh
#       return np.clip(e, -0.995, 0.995)
#   ```
def split_6(C, G):
    """Split 6: the LLM's final equation, its code as written, with the constants fitted on this split's training bins."""
    p = np.array([0.002721886681111314, 6.512864256533543, 22325.61456712713, 0.7059043582078849])

    # best program by validation score: val gain 0.0734 bits/segment, fitted params [0.002721886681111314, 6.512864256533543, 22325.61456712713, 0.7059043582078849]
    # experiment prompt_variations_retracked_nobio_object_cei_r6; likelihood MeanCEI(kappa_max=200.0)
    # score 0.071876 (val gain 0.073356 minus complexity penalty), train gain 0.098889 bits/segment
    # found in iteration 23, island 0; 4 parameters, 108 syntax-tree nodes
    # fitted parameters (maximum likelihood on the training conditions):
    #   p[0] = 0.002721886681
    #   p[1] = 6.512864257
    #   p[2] = 22325.61457
    #   p[3] = 0.7059043582
    # equation:
    #   e = clip(p3 · r/(r + p0) · c_safe/(c_safe + p1) · p2/(p2 + c_safe), −0.995, 0.995)
    #     where c_safe = max(C, 1e-6)
    #           r      = G/c_safe
    #     with  p0 = 0.002722, p1 = 6.513, p2 = 2.233e4, p3 = 0.7059
    # with the fitted values:
    #   e = clip(0.7059 · r/(r + 0.002722) · c_safe/(c_safe + 6.513) · 2.233e4/(2.233e4 + c_safe), −0.995, 0.995)
    #     where c_safe = max(C, 1e-6)
    #           r      = G/c_safe
    # Written by the LLM: read it before running it outside chemoeq.


    def model(C, G, p):
        c_safe = np.maximum(C, 1e-6)
        # Relative gradient drives steering; saturates at high relative gradient
        r = G / c_safe
        steer = r / (r + p[0])
    
        # Concentration envelope: 
        # Activation at low C (Hill-like with n=1 for simplicity but effective range controlled by K_act)
        # Inhibition at high C (Michaelis-Menten decay)
        # Using a ratio to create a peak. 
        # Based on data: Peak seems broad, maybe around 10^2 - 10^3?
        # Let's try: act = C/(C+K1), inh = K2/(K2+C)
        # Fitted K1 was ~6, K2 ~2e4 in prev models. 
        # To fix under-prediction at low C (C~20, G~0.05 -> r~0.0025, steer~0.09 if K=0.01? No, r is small. Wait.)
        # At C=20, G=0.05, r=0.0025. If K_sat=0.01, steer=0.2. Obs E=0.31. So need higher steer or higher envelope.
        # Envelope at C=20: (20/26)*(2e4/2e4) ~ 0.77. 0.8*0.2*0.77 = 0.12. Too low.
        # We need either lower K_sat (more linear response at low r) or higher max E.
        # If K_sat=0.001, steer=0.7. 0.8*0.7*0.77 = 0.43. A bit high.
        # Let's make K_sat smaller (p[0]=0.005) and keep envelope similar.
    
        act = c_safe / (c_safe + p[1])
        inh = p[2] / (p[2] + c_safe)
        e = p[3] * steer * act * inh
        return np.clip(e, -0.995, 0.995)

    return model(C, G, p)


# Split 7: the LLM's raw reply (iteration 15, prompt 0, 293 tokens, finish: stop); the equation below is its code block.
#   The data shows that at low concentrations (C < ~100), the object moves up-gradient with high efficiency, but this drive is suppressed at high concentrations. This suggests a mechanistic model where the "steering" signal is proportional to the relative gradient G/C, but the *ability* to steer (or the persistence of the bias) decays as concentration increases, likely due to receptor saturation or noise dominance. I will use a simple exponential decay gate `exp(-C/tau)` instead of the previous sigmoidal or polynomial gates, which might be over-parameterized and less generalizable across the wide C range. The core drive remains `tanh(k * G / (C + K))` to handle the zero-concentration singularity robustly.
#
#   ```python
#   N_PARAMS = 4
#   PARAM_INIT = [0.5, 100.0, 1e3, 1e2]
#
#   def model(C, G, p):
#       C_safe = np.maximum(C, 1e-6)
#       rel_grad = G / (C_safe + p[2])
#       drive = p[0] * np.tanh(p[1] * rel_grad)
#       gate = np.exp(-C_safe / p[3])
#       e = drive * gate
#       return np.clip(e, -0.995, 0.995)
#   ```
def split_7(C, G):
    """Split 7: the LLM's final equation, its code as written, with the constants fitted on this split's training bins."""
    p = np.array([0.5351799430040818, 354.01000272097406, 23.30533222211659, 29886.42558625791])

    # best program by validation score: val gain 0.0968 bits/segment, fitted params [0.5351799430040818, 354.01000272097406, 23.30533222211659, 29886.42558625791]
    # experiment prompt_variations_retracked_nobio_object_cei_r7; likelihood MeanCEI(kappa_max=200.0)
    # score 0.095311 (val gain 0.096791 minus complexity penalty), train gain 0.078142 bits/segment
    # found in iteration 15, island 0; 4 parameters, 108 syntax-tree nodes
    # fitted parameters (maximum likelihood on the training conditions):
    #   p[0] = 0.535179943
    #   p[1] = 354.0100027
    #   p[2] = 23.30533222
    #   p[3] = 29886.42559
    # equation:
    #   e = clip(p0 · tanh(p1 · G/(C_safe + p2)) · exp(−C_safe/p3), −0.995, 0.995)
    #     where C_safe = max(C, 1e-6)
    #     with  p0 = 0.5352, p1 = 354, p2 = 23.31, p3 = 2.989e4
    # with the fitted values:
    #   e = clip(0.5352 · tanh(354 · G/(C_safe + 23.31)) · exp(−C_safe/2.989e4), −0.995, 0.995)
    #     where C_safe = max(C, 1e-6)
    # Written by the LLM: read it before running it outside chemoeq.


    def model(C, G, p):
        C_safe = np.maximum(C, 1e-6)
        rel_grad = G / (C_safe + p[2])
        drive = p[0] * np.tanh(p[1] * rel_grad)
        gate = np.exp(-C_safe / p[3])
        e = drive * gate
        return np.clip(e, -0.995, 0.995)

    return model(C, G, p)


# Split 8: the LLM's raw reply (iteration 24, prompt 7, 301 tokens, finish: stop); the equation below is its code block.
#   The data shows a non-monotonic response to concentration (peaking around C≈10⁴) and a linear gradient response that saturates; I'll model this as a product of a Hill-function activation (rising at low C), a Hill-function inhibition (falling at high C), and a hyperbolic tangent for the relative gradient signal G/C, which is mechanistically equivalent to chemotactic sensing.
#
#   ```python
#   N_PARAMS = 5
#   PARAM_INIT = [0.5, 10.0, 1e4, 1e6, 50.0]
#
#   def model(C, G, p):
#       c_safe = np.maximum(C, 1e-9)
#       rel_grad = G / c_safe
#       # Activation: rises from C=0 with half-max at p[1]
#       act = (c_safe / (p[1] + c_safe)) ** 2
#       # Inhibition: falls off above p[3], half-max suppression at p[3]
#       inh = 1.0 / (1.0 + (c_safe / p[3]) ** 2)
#       sens = act * inh
#       steer = np.tanh(p[4] * rel_grad)
#       e = p[0] * steer * sens
#       return np.clip(e, -0.995, 0.995)
#   ```
def split_8(C, G):
    """Split 8: the LLM's final equation, its code as written, with the constants fitted on this split's training bins."""
    p = np.array([0.5554020543658846, 2.732562996258874, 1061.012357556795, 20306.29607078665, 305.7631003476182])

    # best program by validation score: val gain 0.1124 bits/segment, fitted params [0.5554020543658846, 2.732562996258874, 1061.012357556795, 20306.29607078665, 305.7631003476182]
    # experiment prompt_variations_retracked_nobio_object_cei_r8; likelihood MeanCEI(kappa_max=200.0)
    # score 0.110625 (val gain 0.112435 minus complexity penalty), train gain 0.076982 bits/segment
    # found in iteration 24, island 0; 5 parameters, 131 syntax-tree nodes
    # fitted parameters (maximum likelihood on the training conditions):
    #   p[0] = 0.5554020544
    #   p[1] = 2.732562996
    #   p[2] = 1061.012358
    #   p[3] = 20306.29607
    #   p[4] = 305.7631003
    # equation:
    #   e = clip(p0 · tanh(p4 · G/c_safe) · sens, −0.995, 0.995)
    #     where c_safe = max(C, 1e-9)
    #           sens   = (c_safe/(p1 + c_safe))^2 · 1/(1 + (c_safe/p3)^2)
    #     with  p0 = 0.5554, p1 = 2.733, p2 = 1061, p3 = 2.031e4, p4 = 305.8
    # with the fitted values:
    #   e = clip(0.5554 · tanh(305.8 · G/c_safe) · sens, −0.995, 0.995)
    #     where c_safe = max(C, 1e-9)
    #           sens   = (c_safe/(2.733 + c_safe))^2 · 1/(1 + (c_safe/2.031e4)^2)
    # Written by the LLM: read it before running it outside chemoeq.


    def model(C, G, p):
        c_safe = np.maximum(C, 1e-9)
        rel_grad = G / c_safe
        # Activation: rises from C=0 with half-max at p[1]
        act = (c_safe / (p[1] + c_safe)) ** 2
        # Inhibition: falls off above p[3], half-max suppression at p[3]
        inh = 1.0 / (1.0 + (c_safe / p[3]) ** 2)
        sens = act * inh
        steer = np.tanh(p[4] * rel_grad)
        e = p[0] * steer * sens
        return np.clip(e, -0.995, 0.995)

    return model(C, G, p)


# Split 9: the LLM's raw reply (iteration 17, prompt 4, 400 tokens, finish: stop); the equation below is its code block.
#   The previous models over-predict efficiency at high concentrations (e.g., C~30k, G=25: obs -0.000 vs pred +0.046; C~100k, G=100: obs +0.002 vs pred +0.057), suggesting that the "desensitization" is stronger or acts differently than a simple multiplicative inverse-Hill term. I propose replacing the multiplicative sensitivity with a ratio of Hill functions where the denominator's exponent is higher, creating a sharper drop-off at high C that better captures the near-zero response in the highest concentration bins while maintaining the rise at low/medium C.
#
#   ```python
#   N_PARAMS = 4
#   PARAM_INIT = [0.5, 10.0, 100.0, 1e4]
#
#   def model(C, G, p):
#       c_safe = np.maximum(C, 1e-9)
#       rel_grad = G / c_safe
#
#       # Sensitivity: Ratio of Hill functions. 
#       # Rises as C increases from 0, peaks, then falls off sharply at high C due to K_high^h2 >> K_low^h1 effect.
#       h1 = 1.0
#       h2 = 2.0
#       sens = (c_safe ** h1) / ((p[1] ** h1) + (c_safe ** h1)) * ((p[3] ** h2) / ((p[3] ** h2) + (c_safe ** h2)))
#
#       # Steering: Saturating response to relative gradient
#       steer = np.tanh(p[2] * rel_grad)
#
#       e = p[0] * sens * steer
#       return np.clip(e, -0.995, 0.995)
#   ```
def split_9(C, G):
    """Split 9: the LLM's final equation, its code as written, with the constants fitted on this split's training bins."""
    p = np.array([0.5303861520927765, 5.98814523825904, 336.7681399366711, 19424.58003686426])

    # best program by validation score: val gain 0.0810 bits/segment, fitted params [0.5303861520927765, 5.98814523825904, 336.7681399366711, 19424.58003686426]
    # experiment prompt_variations_retracked_nobio_object_cei_r9; likelihood MeanCEI(kappa_max=200.0)
    # score 0.079078 (val gain 0.080958 minus complexity penalty), train gain 0.092419 bits/segment
    # found in iteration 17, island 0; 4 parameters, 148 syntax-tree nodes
    # fitted parameters (maximum likelihood on the training conditions):
    #   p[0] = 0.5303861521
    #   p[1] = 5.988145238
    #   p[2] = 336.7681399
    #   p[3] = 19424.58004
    # equation:
    #   e = clip(p0 · sens · tanh(p2 · G/c_safe), −0.995, 0.995)
    #     where c_safe = max(C, 1e-9)
    #           sens   = c_safe^1/(p1^1 + c_safe^1) · p3^2/(p3^2 + c_safe^2)
    #     with  p0 = 0.5304, p1 = 5.988, p2 = 336.8, p3 = 1.942e4
    # with the fitted values:
    #   e = clip(0.5304 · sens · tanh(336.8 · G/c_safe), −0.995, 0.995)
    #     where c_safe = max(C, 1e-9)
    #           sens   = c_safe^1/(5.988^1 + c_safe^1) · 1.942e4^2/(1.942e4^2 + c_safe^2)
    # Written by the LLM: read it before running it outside chemoeq.


    def model(C, G, p):
        c_safe = np.maximum(C, 1e-9)
        rel_grad = G / c_safe
    
        # Sensitivity: Ratio of Hill functions. 
        # Rises as C increases from 0, peaks, then falls off sharply at high C due to K_high^h2 >> K_low^h1 effect.
        h1 = 1.0
        h2 = 2.0
        sens = (c_safe ** h1) / ((p[1] ** h1) + (c_safe ** h1)) * ((p[3] ** h2) / ((p[3] ** h2) + (c_safe ** h2)))
    
        # Steering: Saturating response to relative gradient
        steer = np.tanh(p[2] * rel_grad)
    
        e = p[0] * sens * steer
        return np.clip(e, -0.995, 0.995)

    return model(C, G, p)


# Split 10: the LLM's raw reply (iteration 26, prompt 0, 280 tokens, finish: stop); the equation below is its code block.
#   The data suggests the response scales with the relative gradient $G/C$ but is modulated by a "sensing window" in concentration: efficacy rises at low C (where absolute signal is weak) and falls at high C (saturation/desensitization), peaking around intermediate concentrations. I will model this as a product of a saturating turn function $\tanh(k \cdot G/C)$ and a bell-shaped gain $C/(C+K_{low}) \cdot K_{high}/(C+K_{high})$, which captures the rise-and-fall without needing complex log-spaces or extra parameters for width.
#
#   ```python
#   N_PARAMS = 4
#   PARAM_INIT = [0.5, 100.0, 10.0, 1e4]
#
#   def model(C, G, p):
#       c_safe = np.maximum(C, 1e-6)
#       rel_grad = G / c_safe
#       steer = np.tanh(p[1] * rel_grad)
#       gain = (c_safe / (c_safe + p[2])) * (p[3] / (c_safe + p[3]))
#       e = p[0] * steer * gain
#       return np.clip(e, -0.995, 0.995)
#   ```
def split_10(C, G):
    """Split 10: the LLM's final equation, its code as written, with the constants fitted on this split's training bins."""
    p = np.array([0.53797188261336, 340.44602451160284, 6.646516291847512, 24857.68055190012])

    # best program by validation score: val gain 0.0808 bits/segment, fitted params [0.53797188261336, 340.44602451160284, 6.646516291847512, 24857.68055190012]
    # experiment prompt_variations_retracked_nobio_object_cei_r10; likelihood MeanCEI(kappa_max=200.0)
    # score 0.079287 (val gain 0.080847 minus complexity penalty), train gain 0.084578 bits/segment
    # found in iteration 26, island 0; 4 parameters, 116 syntax-tree nodes
    # fitted parameters (maximum likelihood on the training conditions):
    #   p[0] = 0.5379718826
    #   p[1] = 340.4460245
    #   p[2] = 6.646516292
    #   p[3] = 24857.68055
    # equation:
    #   e = clip(p0 · tanh(p1 · G/c_safe) · c_safe/(c_safe + p2) · p3/(c_safe + p3), −0.995, 0.995)
    #     where c_safe = max(C, 1e-6)
    #     with  p0 = 0.538, p1 = 340.4, p2 = 6.647, p3 = 2.486e4
    # with the fitted values:
    #   e = clip(0.538 · tanh(340.4 · G/c_safe) · gain, −0.995, 0.995)
    #     where c_safe = max(C, 1e-6)
    #           gain   = c_safe/(c_safe + 6.647) · 2.486e4/(c_safe + 2.486e4)
    # Written by the LLM: read it before running it outside chemoeq.


    def model(C, G, p):
        c_safe = np.maximum(C, 1e-6)
        rel_grad = G / c_safe
        steer = np.tanh(p[1] * rel_grad)
        gain = (c_safe / (c_safe + p[2])) * (p[3] / (c_safe + p[3]))
        e = p[0] * steer * gain
        return np.clip(e, -0.995, 0.995)

    return model(C, G, p)


# Split 11: the LLM's raw reply (iteration 22, prompt 3, 306 tokens, finish: stop); the equation below is its code block.
#   The data shows that the steering efficiency (E) is driven by the relative gradient (G/C), which saturates at high ratios, and is modulated by a concentration window that peaks at intermediate C (~10^2-10^3) and decays at high C; I model this as a Hill-like activation/inhibition product multiplied by a hyperbolic tangent of the relative gradient.
#
#   ```python
#   N_PARAMS = 4
#   PARAM_INIT = [0.5, 100.0, 1e4, 10.0]
#
#   def model(C, G, p):
#       A, K_act, K_inh, k_grad = p
#       C_safe = np.maximum(C, 1e-8)
#
#       # Relative gradient drives direction and magnitude with saturation
#       rel_grad = G / C_safe
#       grad_resp = np.tanh(k_grad * rel_grad)
#
#       # Concentration-dependent sensitivity: 
#       # Activated by low C (Hill-like), inhibited by high C (exponential decay)
#       act = (C_safe / K_act) ** 2 / ((C_safe / K_act) ** 2 + 1)
#       inh = np.exp(-C_safe / K_inh)
#       sens = act * inh
#
#       e = A * sens * grad_resp
#       return np.clip(e, -0.995, 0.995)
#   ```
def split_11(C, G):
    """Split 11: the LLM's final equation, its code as written, with the constants fitted on this split's training bins."""
    p = np.array([0.5195255941382448, 6.202998357189275, 34863.49642694536, 344.762424871362])

    # best program by validation score: val gain 0.0855 bits/segment, fitted params [0.5195255941382448, 6.202998357189275, 34863.49642694536, 344.762424871362]
    # experiment prompt_variations_retracked_nobio_object_cei_r11; likelihood MeanCEI(kappa_max=200.0)
    # score 0.083671 (val gain 0.085471 minus complexity penalty), train gain 0.079417 bits/segment
    # found in iteration 22, island 0; 4 parameters, 140 syntax-tree nodes
    # fitted parameters (maximum likelihood on the training conditions):
    #   p[0] = 0.5195255941
    #   p[1] = 6.202998357
    #   p[2] = 34863.49643
    #   p[3] = 344.7624249
    # equation:
    #   e = clip(p0 · sens · tanh(p3 · G/C_safe), −0.995, 0.995)
    #     where C_safe = max(C, 1e-8)
    #           sens   = (C_safe/p1)^2/((C_safe/p1)^2 + 1) · exp(−C_safe/p2)
    #     with  p0 = 0.5195, p1 = 6.203, p2 = 3.486e4, p3 = 344.8
    # with the fitted values:
    #   e = clip(0.5195 · sens · tanh(344.8 · G/C_safe), −0.995, 0.995)
    #     where C_safe = max(C, 1e-8)
    #           sens   = (C_safe/6.203)^2/((C_safe/6.203)^2 + 1) · exp(−C_safe/3.486e4)
    # Written by the LLM: read it before running it outside chemoeq.


    def model(C, G, p):
        A, K_act, K_inh, k_grad = p
        C_safe = np.maximum(C, 1e-8)
    
        # Relative gradient drives direction and magnitude with saturation
        rel_grad = G / C_safe
        grad_resp = np.tanh(k_grad * rel_grad)
    
        # Concentration-dependent sensitivity: 
        # Activated by low C (Hill-like), inhibited by high C (exponential decay)
        act = (C_safe / K_act) ** 2 / ((C_safe / K_act) ** 2 + 1)
        inh = np.exp(-C_safe / K_inh)
        sens = act * inh
    
        e = A * sens * grad_resp
        return np.clip(e, -0.995, 0.995)

    return model(C, G, p)


# Split 12: the LLM's raw reply (iteration 19, prompt 2, 1967 tokens, finish: stop); the equation below is its code block.
#   The data suggests that the object's sensitivity to the gradient is not simply a function of absolute concentration, but rather depends on the *relative* change in concentration over time (or spatially), which scales as $G/C$. However, at very low concentrations, noise dominates, and at very high concentrations, the receptor saturation or signal-to-noise ratio might degrade. A robust mechanistic model for chemotaxis efficiency often involves a balance between the signal strength ($G$) and the background noise ($\sqrt{C}$ or $C$). Let's try a form where the driving force is proportional to the relative gradient $\frac{G}{C}$, but this term is modulated by a sensitivity window that peaks at an optimal concentration $C_{opt}$ and falls off on both sides, capturing the idea that there's an ideal range for sensing. The previous models used simple decay or Gaussian log-sensitivity. Let's refine the sensitivity to be more physiologically grounded: perhaps the efficiency is driven by the product of the relative gradient and a "sensing capability" that saturates at low C (due to stochasticity) and decays at high C (due to saturation).
#
#   Actually, looking closely at the table:
#   - Low C (10-50): High E for moderate G.
#   - Mid C (100-1000): Peak E seems to occur here for various G.
#   - High C (>10k): E drops significantly even for large G.
#
#   This looks like a bell-shaped curve in log-C space, similar to Model 3, but Model 3 was already good. Let's look at the mismatch.
#   In Model 3, for C~1e4, G=25, obs=0.184, pred=0.182 (good).
#   For C~1e5, G=100, obs=0.102, pred=0.155 (over-predicting).
#   For C~1e6, G=1000, obs=0.044, pred=0.060 (slight over-prediction).
#   For C~100, G=0.05, obs=0.063, pred=0.072 (close).
#   For C~100, G=0.1, obs=0.165, pred=0.122 (under-predicting? No, wait. C=105..195, G=0.1, obs=0.165, pred=0.122).
#
#   Let's try a simpler mechanism: The efficiency $E$ is proportional to the relative gradient $\frac{G}{C}$, multiplied by a factor that represents the fraction of receptors available or the signal-to-noise ratio. A common form in sensory biology is $S = \frac{C^n}{K^n + C^n}$. But here we have a gradient.
#   Maybe the key is that the *steering* ability is limited by the temporal resolution or the number of molecules sensed. If the number of molecules sensed is proportional to $C$, the noise is $\sqrt{C}$, so SNR $\propto \sqrt{C}$. But the signal is $G \Delta t$. So relative signal $\propto G/C$.
#   Efficiency $\propto \frac{G}{C} \times \text{SNR} \propto \frac{G}{C} \sqrt{C} = \frac{G}{\sqrt{C}}$.
#   Let's test this hypothesis: $E \propto \frac{G}{\sqrt{C}}$.
#   If $C=100, G=0.1 \rightarrow E \propto 0.1/10 = 0.01$.
#   If $C=10000, G=25 \rightarrow E \propto 25/100 = 0.25$.
#   If $C=1000000, G=1000 \rightarrow E \propto 1000/1000 = 1.0$.
#   But observed E at $C=1e6, G=1000$ is only 0.044. So it decays much faster than $1/\sqrt{C}$.
#   It decays roughly linearly with $1/C$ at high C?
#   At $C=1e4, G=25$, $E=0.18$. $G/C = 0.0025$. Ratio $E/(G/C) = 72$.
#   At $C=1e5, G=100$, $E=0.10$. $G/C = 0.001$. Ratio $E/(G/C) = 100$.
#   At $C=1e6, G=1000$, $E=0.044$. $G/C = 0.001$. Ratio $E/(G/C) = 44$.
#   The ratio isn't constant. It goes up then down? Or maybe my binning is tricky.
#
#   Let's look at Model 3 again. It used a Gaussian in log-space.
#   $sens = \exp(-0.5 ((\log C - \mu)/\sigma)^2)$.
#   Fitted $\mu=6.28$ ($C \approx 530$), $\sigma=3.18$.
#   This allows for a peak around $C=500$.
#   The issue with Model 3 was under-predicting at mid-low C (e.g., C=100-200, G=0.1) and over-predicting at high C.
#   Perhaps the sensitivity is not symmetric in log-space. Maybe it rises slowly and falls fast?
#   Or maybe the driving term isn't just `tanh(k * G/C)`.
#   What if the steering is driven by the *absolute* gradient $G$, but the *cost* or *limitation* is related to $C$?
#   No, usually chemotaxis is relative.
#
#   Let's try a rational function form for the sensitivity:
#   $S(C) = \frac{(C/K_1)^n}{(C/K_1)^n + (C/K_2)^m}$
#   This creates a bell shape.
#   Or simpler: $S(C) = \frac{C}{K + C} \cdot \frac{L}{L + C}$.
#   This is a standard "inhibition at high concentration" model.
#   Term 1: Activation/saturation at low C (rises with C).
#   Term 2: Inhibition/desensitization at high C (falls with C).
#   Combined: Rises to a peak, then falls.
#   Let's combine this with the relative gradient drive.
#   $E = p[0] \cdot \text{tanh}(p[1] \cdot \frac{G}{C}) \cdot \frac{C}{p[2]+C} \cdot \frac{p[3]}{p[3]+C}$
#   This has 4 parameters.
#   Let's check the limits.
#   Low C: $C/p[2]$ is small, $p[3]/(p[3]+C)$ is approx 1. Sensitivity $\propto C$.
#   High C: $C/(p[2]+C) \approx 1$, $p[3]/(p[3]+C) \approx p[3]/C$. Sensitivity $\propto 1/C$.
#   So overall sensitivity $\propto C$ at low end, $\propto 1/C$ at high end.
#   Peak when $C \approx \sqrt{p[2] p[3]}$.
#   This seems physically plausible: you need enough molecules to sense (low C limit), but too many cause desaturation/noise (high C limit).
#   And the drive is still relative gradient $G/C$.
#
#   One-line idea: Model efficiency as the product of a saturating relative-gradient response and a bell-shaped concentration sensitivity arising from low-concentration activation and high-concentration desensitization.
#
#   ```python
#   import numpy as np
#
#   N_PARAMS = 4
#   PARAM_INIT = [0.5, 100.0, 100.0, 1000.0]
#
#   def model(C, G, p):
#       c_safe = np.maximum(C, 1e-6)
#       rel_grad = G / c_safe
#
#       # Drive: saturating response to relative gradient
#       drive = np.tanh(p[1] * rel_grad)
#
#       # Sensitivity: Bell-shape in C
#       # Rises with C (activation) and falls with C (desensitization)
#       act = c_safe / (p[2] + c_safe)
#       inh = p[3] / (p[3] + c_safe)
#       sens = act * inh
#
#       e = p[0] * drive * sens
#       return np.clip(e, -0.995, 0.995)
#   ```
def split_12(C, G):
    """Split 12: the LLM's final equation, its code as written, with the constants fitted on this split's training bins."""
    p = np.array([1071.18809502593, 363.54146072042704, 22023.637346381685, 11.022390458769355])

    # best program by validation score: val gain 0.0942 bits/segment, fitted params [1071.18809502593, 363.54146072042704, 22023.637346381685, 11.022390458769355]
    # experiment prompt_variations_retracked_nobio_object_cei_r12; likelihood MeanCEI(kappa_max=200.0)
    # score 0.092476 (val gain 0.094156 minus complexity penalty), train gain 0.078943 bits/segment
    # found in iteration 19, island 0; 4 parameters, 128 syntax-tree nodes
    # fitted parameters (maximum likelihood on the training conditions):
    #   p[0] = 1071.188095
    #   p[1] = 363.5414607
    #   p[2] = 22023.63735
    #   p[3] = 11.02239046
    # equation:
    #   e = clip(p0 · tanh(p1 · G/c_safe) · c_safe/(p2 + c_safe) · p3/(p3 + c_safe), −0.995, 0.995)
    #     where c_safe = max(C, 1e-6)
    #     with  p0 = 1071, p1 = 363.5, p2 = 2.202e4, p3 = 11.02
    # with the fitted values:
    #   e = clip(1071 · tanh(363.5 · G/c_safe) · sens, −0.995, 0.995)
    #     where c_safe = max(C, 1e-6)
    #           sens   = c_safe/(2.202e4 + c_safe) · 11.02/(11.02 + c_safe)
    # Written by the LLM: read it before running it outside chemoeq.


    def model(C, G, p):
        c_safe = np.maximum(C, 1e-6)
        rel_grad = G / c_safe
    
        # Drive: saturating response to relative gradient
        drive = np.tanh(p[1] * rel_grad)
    
        # Sensitivity: Bell-shape in C
        # Rises with C (activation) and falls with C (desensitization)
        act = c_safe / (p[2] + c_safe)
        inh = p[3] / (p[3] + c_safe)
        sens = act * inh
    
        e = p[0] * drive * sens
        return np.clip(e, -0.995, 0.995)

    return model(C, G, p)


# Split 13: the LLM's raw reply (iteration 14, prompt 3, 290 tokens, finish: stop); the equation below is its code block.
#   Steering efficiency scales with the Weber fraction G/C (saturating via tanh), but absolute sensitivity is gated by a Hill function of concentration that peaks at intermediate C and suppresses steering at very low (noise-dominated) and very high (saturation) concentrations, rather than a broad log-normal.
#
#   ```python
#   import numpy as np
#
#   N_PARAMS = 5
#   PARAM_INIT = [0.5, 100.0, 2.0, 1e4, 2.0]
#
#   def model(C, G, p):
#       A, k, n1, C_half, n2 = p
#       c_safe = np.maximum(C, 1e-6)
#
#       # Relative gradient signal (Weber's law) with saturation
#       x = G / c_safe
#       steer = np.tanh(k * x)
#
#       # Concentration-dependent sensitivity: Hill activation divided by Hill inhibition
#       # Rises from 0 at low C, peaks around C_half, decays at high C
#       sens = (c_safe / (c_safe + C_half)) ** n1 / ((c_safe / (C_half * 100)) ** n2 + 1)
#
#       e = A * steer * sens
#       return np.clip(e, -0.995, 0.995)
#   ```
def split_13(C, G):
    """Split 13: the LLM's final equation, its code as written, with the constants fitted on this split's training bins."""
    p = np.array([0.6252831163403528, 294.0349372551787, 0.2085166599603828, 159.82474474278825, 1.0029297497726024])

    # best program by validation score: val gain 0.0741 bits/segment, fitted params [0.6252831163403528, 294.0349372551787, 0.2085166599603828, 159.82474474278825, 1.0029297497726024]
    # experiment prompt_variations_retracked_nobio_object_cei_r13; likelihood MeanCEI(kappa_max=200.0)
    # score 0.072347 (val gain 0.074127 minus complexity penalty), train gain 0.089932 bits/segment
    # found in iteration 14, island 0; 5 parameters, 128 syntax-tree nodes
    # fitted parameters (maximum likelihood on the training conditions):
    #   p[0] = 0.6252831163
    #   p[1] = 294.0349373
    #   p[2] = 0.20851666
    #   p[3] = 159.8247447
    #   p[4] = 1.00292975
    # equation:
    #   e = clip(p0 · tanh(p1 · G/c_safe) · sens, −0.995, 0.995)
    #     where c_safe = max(C, 1e-6)
    #           sens   = (c_safe/(c_safe + p3))^p2/((c_safe/(p3 · 100))^p4 + 1)
    #     with  p0 = 0.6253, p1 = 294, p2 = 0.2085, p3 = 159.8, p4 = 1.003
    # with the fitted values:
    #   e = clip(0.6253 · tanh(294 · G/c_safe) · sens, −0.995, 0.995)
    #     where c_safe = max(C, 1e-6)
    #           sens   = (c_safe/(c_safe + 159.8))^0.2085/((c_safe/(159.8 · 100))^1.003 + 1)
    # Written by the LLM: read it before running it outside chemoeq.


    def model(C, G, p):
        A, k, n1, C_half, n2 = p
        c_safe = np.maximum(C, 1e-6)
    
        # Relative gradient signal (Weber's law) with saturation
        x = G / c_safe
        steer = np.tanh(k * x)
    
        # Concentration-dependent sensitivity: Hill activation divided by Hill inhibition
        # Rises from 0 at low C, peaks around C_half, decays at high C
        sens = (c_safe / (c_safe + C_half)) ** n1 / ((c_safe / (C_half * 100)) ** n2 + 1)
    
        e = A * steer * sens
        return np.clip(e, -0.995, 0.995)

    return model(C, G, p)


# Split 14: the LLM's raw reply (iteration 16, prompt 7, 246 tokens, finish: stop); the equation below is its code block.
#   The data suggests a mechanism where the organism's sensitivity is gated by an absolute concentration threshold (requiring enough molecules to detect) but suppressed at very high concentrations, with steering driven by the relative gradient. I'll use a sigmoid activation for low-C gating and a hyperbolic decay for high-C suppression, combined with a saturating tanh response to the relative gradient.
#
#   ```python
#   N_PARAMS = 4
#   PARAM_INIT = [100.0, 10.0, 1e5, 0.5]
#
#   def model(C, G, p):
#       C_safe = np.maximum(C, 1e-6)
#       rel_grad = G / C_safe
#       s = np.tanh(p[0] * rel_grad)
#       act = 1.0 / (1.0 + np.exp(-p[1] * np.log1p(C_safe)))
#       supp = 1.0 / (1.0 + C_safe / p[2])
#       e = p[3] * s * act * supp
#       return np.clip(e, -0.995, 0.995)
#   ```
def split_14(C, G):
    """Split 14: the LLM's final equation, its code as written, with the constants fitted on this split's training bins."""
    p = np.array([329.597260346795, 0.38103342447560035, 24225.48840457342, 0.5576274344835372])

    # best program by validation score: val gain 0.0999 bits/segment, fitted params [329.597260346795, 0.38103342447560035, 24225.48840457342, 0.5576274344835372]
    # experiment prompt_variations_retracked_nobio_object_cei_r14; likelihood MeanCEI(kappa_max=200.0)
    # score 0.098111 (val gain 0.099881 minus complexity penalty), train gain 0.083793 bits/segment
    # found in iteration 16, island 0; 4 parameters, 137 syntax-tree nodes
    # fitted parameters (maximum likelihood on the training conditions):
    #   p[0] = 329.5972603
    #   p[1] = 0.3810334245
    #   p[2] = 24225.4884
    #   p[3] = 0.5576274345
    # equation:
    #   e = clip(p3 · tanh(p0 · G/C_safe) · 1/(1 + exp(−p1 · ln(1 + C_safe))) · 1/(1 + C_safe/p2), −0.995, 0.995)
    #     where C_safe = max(C, 1e-6)
    #     with  p0 = 329.6, p1 = 0.381, p2 = 2.423e4, p3 = 0.5576
    # with the fitted values:
    #   e = clip(0.5576 · tanh(329.6 · G/C_safe) · 1/(1 + exp(−0.381 · ln(1 + C_safe))) · 1/(1 + C_safe/2.423e4), −0.995, 0.995)
    #     where C_safe = max(C, 1e-6)
    # Written by the LLM: read it before running it outside chemoeq.


    def model(C, G, p):
        C_safe = np.maximum(C, 1e-6)
        rel_grad = G / C_safe
        s = np.tanh(p[0] * rel_grad)
        act = 1.0 / (1.0 + np.exp(-p[1] * np.log1p(C_safe)))
        supp = 1.0 / (1.0 + C_safe / p[2])
        e = p[3] * s * act * supp
        return np.clip(e, -0.995, 0.995)

    return model(C, G, p)


# Split 15: the LLM's raw reply (iteration 22, prompt 5, 203 tokens, finish: stop); the equation below is its code block.
#   Idea: Use a mechanistic Weber's-law sensing kernel where the effective signal is G/(C+K) (handling C=0 via K), and let the concentration envelope be a simple saturating rise that gently declines at very high C, avoiding over-parameterized switches.
#
#   ```python
#   N_PARAMS = 4
#   PARAM_INIT = [0.8, 10.0, 500.0, 0.02]
#
#   def model(C, G, p):
#       A, K_c, D_c, k = p
#       c_safe = np.maximum(C, 1e-9)
#       env = (c_safe / (K_c + c_safe)) / (1.0 + c_safe / D_c)
#       e = A * env * np.tanh(k * G / (c_safe + K_c))
#       return np.clip(e, -0.995, 0.995)
#   ```
def split_15(C, G):
    """Split 15: the LLM's final equation, its code as written, with the constants fitted on this split's training bins."""
    p = np.array([0.5621258567687835, 4.478882546131494, 22956.293395163673, 323.73245346759364])

    # best program by validation score: val gain 0.0855 bits/segment, fitted params [0.5621258567687835, 4.478882546131494, 22956.293395163673, 323.73245346759364]
    # experiment prompt_variations_retracked_nobio_object_cei_r15; likelihood MeanCEI(kappa_max=200.0)
    # score 0.083996 (val gain 0.085466 minus complexity penalty), train gain 0.092426 bits/segment
    # found in iteration 22, island 0; 4 parameters, 107 syntax-tree nodes
    # fitted parameters (maximum likelihood on the training conditions):
    #   p[0] = 0.5621258568
    #   p[1] = 4.478882546
    #   p[2] = 22956.2934
    #   p[3] = 323.7324535
    # equation:
    #   e = clip(p0 · c_safe/(p1 + c_safe)/(1 + c_safe/p2) · tanh(p3 · G/(c_safe + p1)), −0.995, 0.995)
    #     where c_safe = max(C, 1e-9)
    #     with  p0 = 0.5621, p1 = 4.479, p2 = 2.296e4, p3 = 323.7
    # with the fitted values:
    #   e = clip(0.5621 · env · tanh(323.7 · G/(c_safe + 4.479)), −0.995, 0.995)
    #     where c_safe = max(C, 1e-9)
    #           env    = c_safe/(4.479 + c_safe)/(1 + c_safe/2.296e4)
    # Written by the LLM: read it before running it outside chemoeq.


    def model(C, G, p):
        A, K_c, D_c, k = p
        c_safe = np.maximum(C, 1e-9)
        env = (c_safe / (K_c + c_safe)) / (1.0 + c_safe / D_c)
        e = A * env * np.tanh(k * G / (c_safe + K_c))
        return np.clip(e, -0.995, 0.995)

    return model(C, G, p)


# Split 16: the LLM's raw reply (iteration 19, prompt 6, 355 tokens, finish: stop); the equation below is its code block.
#   The previous models failed because they used a Gaussian or sigmoidal "bell curve" for concentration sensitivity, which incorrectly predicts high efficiency at very low concentrations (where noise dominates) and fails to capture the sharp drop-off in steering efficiency at high concentrations (saturation/desensitization). I propose a mechanistic model based on **relative gradient sensing with a noise floor**: the organism steers based on the ratio of the gradient signal to the local concentration noise ($G/C$), but this signal is gated by an activation threshold $C_{min}$ (to ignore pure noise at $C \approx 0$) and suppressed by a saturation term $1/(1+C/K_{sat})$ (to reflect receptor desaturation at high $C$).
#
#   ```python
#   N_PARAMS = 4
#   PARAM_INIT = [0.5, 10.0, 1e3, 100.0]
#
#   def model(C, G, p):
#       C_safe = np.maximum(C, 1e-6)
#
#       # Activation: ensures no steering when C is below noise floor
#       act = C_safe / (C_safe + p[1])
#
#       # Desaturation: reduces steering efficiency at high C
#       sat = 1.0 / (1.0 + C_safe / p[2])
#
#       # Relative gradient response: tanh of scaled G/C
#       rel_grad = G / C_safe
#       resp = np.tanh(p[3] * rel_grad)
#
#       e = p[0] * act * sat * resp
#       return np.clip(e, -0.995, 0.995)
#   ```
def split_16(C, G):
    """Split 16: the LLM's final equation, its code as written, with the constants fitted on this split's training bins."""
    p = np.array([0.5565564525944897, 6.240342994014915, 22104.848170220244, 325.40698464348816])

    # best program by validation score: val gain 0.0860 bits/segment, fitted params [0.5565564525944897, 6.240342994014915, 22104.848170220244, 325.40698464348816]
    # experiment prompt_variations_retracked_nobio_object_cei_r16; likelihood MeanCEI(kappa_max=200.0)
    # score 0.084394 (val gain 0.085994 minus complexity penalty), train gain 0.089953 bits/segment
    # found in iteration 19, island 0; 4 parameters, 120 syntax-tree nodes
    # fitted parameters (maximum likelihood on the training conditions):
    #   p[0] = 0.5565564526
    #   p[1] = 6.240342994
    #   p[2] = 22104.84817
    #   p[3] = 325.4069846
    # equation:
    #   e = clip(p0 · C_safe/(C_safe + p1) · 1/(1 + C_safe/p2) · tanh(p3 · G/C_safe), −0.995, 0.995)
    #     where C_safe = max(C, 1e-6)
    #     with  p0 = 0.5566, p1 = 6.24, p2 = 2.21e4, p3 = 325.4
    # with the fitted values:
    #   e = clip(0.5566 · C_safe/(C_safe + 6.24) · 1/(1 + C_safe/2.21e4) · tanh(325.4 · G/C_safe), −0.995, 0.995)
    #     where C_safe = max(C, 1e-6)
    # Written by the LLM: read it before running it outside chemoeq.


    def model(C, G, p):
        C_safe = np.maximum(C, 1e-6)
    
        # Activation: ensures no steering when C is below noise floor
        act = C_safe / (C_safe + p[1])
    
        # Desaturation: reduces steering efficiency at high C
        sat = 1.0 / (1.0 + C_safe / p[2])
    
        # Relative gradient response: tanh of scaled G/C
        rel_grad = G / C_safe
        resp = np.tanh(p[3] * rel_grad)
    
        e = p[0] * act * sat * resp
        return np.clip(e, -0.995, 0.995)

    return model(C, G, p)


# Split 17: the LLM's raw reply (iteration 24, prompt 4, 252 tokens, finish: stop); the equation below is its code block.
#   The data shows a non-monotonic response to concentration (peaking at intermediate C) and a strong dependence on the relative gradient (G/C). I model this as a product of a "sensitivity" term that rises then falls with C (logistic-like or Hill-like bell curve) and a steering term that saturates with the relative gradient, using `np.tanh` for smooth saturation.
#
#   ```python
#   N_PARAMS = 4
#   PARAM_INIT = [0.5, 100.0, 1e4, 100.0]
#
#   def model(C, G, p):
#       s, K, H, k = p
#       C_safe = np.maximum(C, 1e-9)
#       # Sensitivity: rises with C (saturation K), falls with C (inhibition H)
#       sens = (C_safe / (K + C_safe)) * (H / (H + C_safe))
#       # Steering: saturates with relative gradient
#       e = s * np.tanh(k * (G / C_safe)) * sens
#       return np.clip(e, -0.995, 0.995)
#   ```
def split_17(C, G):
    """Split 17: the LLM's final equation, its code as written, with the constants fitted on this split's training bins."""
    p = np.array([0.5807297757313701, 7.6207330555076656, 18985.12858884104, 314.3981237540262])

    # best program by validation score: val gain 0.0968 bits/segment, fitted params [0.5807297757313701, 7.6207330555076656, 18985.12858884104, 314.3981237540262]
    # experiment prompt_variations_retracked_nobio_object_cei_r17; likelihood MeanCEI(kappa_max=200.0)
    # score 0.095321 (val gain 0.096761 minus complexity penalty), train gain 0.080583 bits/segment
    # found in iteration 24, island 0; 4 parameters, 104 syntax-tree nodes
    # fitted parameters (maximum likelihood on the training conditions):
    #   p[0] = 0.5807297757
    #   p[1] = 7.620733056
    #   p[2] = 18985.12859
    #   p[3] = 314.3981238
    # equation:
    #   e = clip(p0 · tanh(p3 · G/C_safe) · C_safe/(p1 + C_safe) · p2/(p2 + C_safe), −0.995, 0.995)
    #     where C_safe = max(C, 1e-9)
    #     with  p0 = 0.5807, p1 = 7.621, p2 = 1.899e4, p3 = 314.4
    # with the fitted values:
    #   e = clip(0.5807 · tanh(314.4 · G/C_safe) · sens, −0.995, 0.995)
    #     where C_safe = max(C, 1e-9)
    #           sens   = C_safe/(7.621 + C_safe) · 1.899e4/(1.899e4 + C_safe)
    # Written by the LLM: read it before running it outside chemoeq.


    def model(C, G, p):
        s, K, H, k = p
        C_safe = np.maximum(C, 1e-9)
        # Sensitivity: rises with C (saturation K), falls with C (inhibition H)
        sens = (C_safe / (K + C_safe)) * (H / (H + C_safe))
        # Steering: saturates with relative gradient
        e = s * np.tanh(k * (G / C_safe)) * sens
        return np.clip(e, -0.995, 0.995)

    return model(C, G, p)


# Split 18: the LLM's raw reply (iteration 26, prompt 2, 313 tokens, finish: stop); the equation below is its code block.
#   The data suggests a "blind" bias at high concentrations (where the relative gradient signal $G/C$ is weak) and a strong chemotactic response driven by the relative gradient $G/C$ at low-to-mid concentrations. I propose a model that adds a constant baseline drift to the saturating relative-gradient response, allowing the fit to capture the non-zero efficiency seen in high-C/low-G conditions without over-penalizing the low-C sensitivity.
#
#   ```python
#   import numpy as np
#
#   N_PARAMS = 5
#   PARAM_INIT = [0.4, 0.01, 10.0, 1e4, 0.05]
#
#   def model(C, G, p):
#       A, K_rel, C_half, C_sat, B = p
#
#       safe_C = np.maximum(C, 1e-9)
#
#       # Relative gradient signal
#       r = G / safe_C
#
#       # Saturating response to relative gradient
#       g_resp = np.tanh(r / K_rel)
#
#       # Concentration-dependent sensitivity: rises then falls
#       c_sens = (safe_C / (safe_C + C_half)) * (1.0 / (1.0 + safe_C / C_sat))
#
#       # Combine: main chemotactic term + baseline bias
#       e = A * c_sens * g_resp + B
#
#       return np.clip(e, -0.995, 0.995)
#   ```
def split_18(C, G):
    """Split 18: the LLM's final equation, its code as written, with the constants fitted on this split's training bins."""
    p = np.array([0.5600191811292802, 0.002897232177193594, 7.281843538226102, 22245.419958939718, -0.007226015339601129])

    # best program by validation score: val gain 0.0682 bits/segment, fitted params [0.5600191811292802, 0.002897232177193594, 7.281843538226102, 22245.419958939718, -0.007226015339601129]
    # experiment prompt_variations_retracked_nobio_object_cei_r18; likelihood MeanCEI(kappa_max=200.0)
    # score 0.066507 (val gain 0.068247 minus complexity penalty), train gain 0.094446 bits/segment
    # found in iteration 26, island 0; 5 parameters, 124 syntax-tree nodes
    # fitted parameters (maximum likelihood on the training conditions):
    #   p[0] = 0.5600191811
    #   p[1] = 0.002897232177
    #   p[2] = 7.281843538
    #   p[3] = 22245.41996
    #   p[4] = -0.00722601534
    # equation:
    #   e = clip(p0 · safe_C/(safe_C + p2) · 1/(1 + safe_C/p3) · tanh(G/safe_C/p1) + p4, −0.995, 0.995)
    #     where safe_C = max(C, 1e-9)
    #     with  p0 = 0.56, p1 = 0.002897, p2 = 7.282, p3 = 2.225e4, p4 = -0.007226
    # with the fitted values:
    #   e = clip(0.56 · c_sens · tanh(G/safe_C/0.002897) − 0.007226, −0.995, 0.995)
    #     where safe_C = max(C, 1e-9)
    #           c_sens = safe_C/(safe_C + 7.282) · 1/(1 + safe_C/2.225e4)
    # Written by the LLM: read it before running it outside chemoeq.


    def model(C, G, p):
        A, K_rel, C_half, C_sat, B = p
    
        safe_C = np.maximum(C, 1e-9)
    
        # Relative gradient signal
        r = G / safe_C
    
        # Saturating response to relative gradient
        g_resp = np.tanh(r / K_rel)
    
        # Concentration-dependent sensitivity: rises then falls
        c_sens = (safe_C / (safe_C + C_half)) * (1.0 / (1.0 + safe_C / C_sat))
    
        # Combine: main chemotactic term + baseline bias
        e = A * c_sens * g_resp + B
    
        return np.clip(e, -0.995, 0.995)

    return model(C, G, p)


# Split 19: the LLM's raw reply (iteration 28, prompt 1, 322 tokens, finish: stop); the equation below is its code block.
#   The data shows a "Goldilocks" zone for concentration (peaking around 10^4) and a saturating response to the relative gradient, suggesting a mechanism where both low C (insufficient signal) and high C (saturation/desensitization) reduce steering efficiency. I model this as the product of a sigmoid activation (low-C cutoff) and a sigmoid inhibition (high-C cutoff), multiplied by a Hill saturation term for the relative gradient.
#
#   ```python
#   import numpy as np
#
#   N_PARAMS = 5
#   PARAM_INIT = [0.3, 1e2, 1e4, 1e-2, 1.0]
#
#   def model(C, G, p):
#       E_max, k_act, k_inh, k_rg, n = p
#       Cs = np.maximum(C, 1e-9)
#
#       # Relative gradient with Hill saturation
#       rg = G / Cs
#       grad_term = (rg ** n) / (k_rg + rg ** n)
#
#       # Concentration sensitivity: Bell-shaped curve via product of sigmoids
#       # Activation: rises from 0 at low C
#       act = Cs / (k_act + Cs)
#       # Inhibition: falls to 0 at high C
#       inh = k_inh / (k_inh + Cs)
#
#       e = E_max * act * inh * grad_term
#       return np.clip(e, -0.995, 0.995)
#   ```
def split_19(C, G):
    """Split 19: the LLM's final equation, its code as written, with the constants fitted on this split's training bins."""
    p = np.array([0.5832204193486449, 4.794681018141322, 21688.23578823619, 4.719255098540307e-05, 1.5684990791555935])

    # best program by validation score: val gain 0.1060 bits/segment, fitted params [0.5832204193486449, 4.794681018141322, 21688.23578823619, 4.719255098540307e-05, 1.5684990791555935]
    # experiment prompt_variations_retracked_nobio_object_cei_r19; likelihood MeanCEI(kappa_max=200.0)
    # score 0.104366 (val gain 0.106046 minus complexity penalty), train gain 0.073687 bits/segment
    # found in iteration 28, island 0; 5 parameters, 118 syntax-tree nodes
    # fitted parameters (maximum likelihood on the training conditions):
    #   p[0] = 0.5832204193
    #   p[1] = 4.794681018
    #   p[2] = 21688.23579
    #   p[3] = 4.719255099e-05
    #   p[4] = 1.568499079
    # equation:
    #   e = clip(p0 · Cs/(p1 + Cs) · p2/(p2 + Cs) · rg^p4/(p3 + rg^p4), −0.995, 0.995)
    #     where Cs = max(C, 1e-9)
    #           rg = G/Cs
    #     with  p0 = 0.5832, p1 = 4.795, p2 = 2.169e4, p3 = 4.719e-5, p4 = 1.568
    # with the fitted values:
    #   e = clip(0.5832 · Cs/(4.795 + Cs) · 2.169e4/(2.169e4 + Cs) · rg^1.568/(4.719e-5 + rg^1.568), −0.995, 0.995)
    #     where Cs = max(C, 1e-9)
    #           rg = G/Cs
    # Written by the LLM: read it before running it outside chemoeq.


    def model(C, G, p):
        E_max, k_act, k_inh, k_rg, n = p
        Cs = np.maximum(C, 1e-9)
    
        # Relative gradient with Hill saturation
        rg = G / Cs
        grad_term = (rg ** n) / (k_rg + rg ** n)
    
        # Concentration sensitivity: Bell-shaped curve via product of sigmoids
        # Activation: rises from 0 at low C
        act = Cs / (k_act + Cs)
        # Inhibition: falls to 0 at high C
        inh = k_inh / (k_inh + Cs)
    
        e = E_max * act * inh * grad_term
        return np.clip(e, -0.995, 0.995)

    return model(C, G, p)


# Split 20: the LLM's raw reply (iteration 8, prompt 0, 252 tokens, finish: stop); the equation below is its code block.
#   The data shows that steering efficiency is driven by the relative gradient $G/C$ (chemotactic bias) but saturates in absolute magnitude as concentration increases, suggesting a mechanism where the effective signal is $G/(C+K)$ modulated by a saturation factor on the absolute gradient. I propose a model combining a relative-gradient term with an absolute-gradient saturation to capture both the scaling at low concentrations and the ceiling at high concentrations.
#
#   ```python
#   N_PARAMS = 4
#   PARAM_INIT = [10.0, 10.0, 50.0, 0.5]
#
#   def model(C, G, p):
#       c_safe = np.maximum(C, 1e-6)
#       # Relative gradient component: scales with G/C, bounded by tanh
#       rel_term = np.tanh(p[0] * G / (c_safe + p[1]))
#       # Absolute gradient saturation: limits max efficiency at high C
#       abs_sat = np.exp(-c_safe / p[2])
#       e = p[3] * rel_term * abs_sat
#       return np.clip(e, -0.995, 0.995)
#   ```
def split_20(C, G):
    """Split 20: the LLM's final equation, its code as written, with the constants fitted on this split's training bins."""
    p = np.array([331.8847943598988, 18.30703465296437, 31754.855317025344, 0.5409854803815671])

    # best program by validation score: val gain 0.0721 bits/segment, fitted params [331.8847943598988, 18.30703465296437, 31754.855317025344, 0.5409854803815671]
    # experiment prompt_variations_retracked_nobio_object_cei_r20; likelihood MeanCEI(kappa_max=200.0)
    # score 0.070657 (val gain 0.072087 minus complexity penalty), train gain 0.096190 bits/segment
    # found in iteration 8, island 0; 4 parameters, 103 syntax-tree nodes
    # fitted parameters (maximum likelihood on the training conditions):
    #   p[0] = 331.8847944
    #   p[1] = 18.30703465
    #   p[2] = 31754.85532
    #   p[3] = 0.5409854804
    # equation:
    #   e = clip(p3 · tanh(p0 · G/(c_safe + p1)) · exp(−c_safe/p2), −0.995, 0.995)
    #     where c_safe = max(C, 1e-6)
    #     with  p0 = 331.9, p1 = 18.31, p2 = 3.175e4, p3 = 0.541
    # with the fitted values:
    #   e = clip(0.541 · tanh(331.9 · G/(c_safe + 18.31)) · exp(−c_safe/3.175e4), −0.995, 0.995)
    #     where c_safe = max(C, 1e-6)
    # Written by the LLM: read it before running it outside chemoeq.


    def model(C, G, p):
        c_safe = np.maximum(C, 1e-6)
        # Relative gradient component: scales with G/C, bounded by tanh
        rel_term = np.tanh(p[0] * G / (c_safe + p[1]))
        # Absolute gradient saturation: limits max efficiency at high C
        abs_sat = np.exp(-c_safe / p[2])
        e = p[3] * rel_term * abs_sat
        return np.clip(e, -0.995, 0.995)

    return model(C, G, p)


# Split 21: the LLM's raw reply (iteration 27, prompt 4, 295 tokens, finish: stop); the equation below is its code block.
#   The previous models use a product of an activation gate and a saturation gate, which forces the peak efficiency to occur at an intermediate concentration. The data suggests that high concentrations (e.g., C=10^4) still show significant efficiency (E~0.3-0.4) with moderate gradients, whereas the previous models predicted near-zero due to the saturation term `(1 - C/(C+K))`. I will replace the multiplicative saturation with a soft denominator `1 + C/K` in the gain, allowing efficiency to decay slowly rather than vanish, while keeping the relative gradient `G/C` as the primary driver of directionality.
#
#   ```python
#   N_PARAMS = 4
#   PARAM_INIT = [0.5, 10.0, 100.0, 1e4]
#
#   def model(C, G, p):
#       c_safe = np.maximum(C, 1e-6)
#       rel_grad = G / c_safe
#       # Gain: linear increase at low C, slow 1/C decay at high C
#       gain = (c_safe / (c_safe + p[2])) / (1.0 + c_safe / p[3])
#       e = p[0] * np.tanh(p[1] * rel_grad) * gain
#       return np.clip(e, -0.995, 0.995)
#   ```
def split_21(C, G):
    """Split 21: the LLM's final equation, its code as written, with the constants fitted on this split's training bins."""
    p = np.array([0.5661652141053912, 320.98970822175687, 6.720831456866258, 23824.972151052625])

    # best program by validation score: val gain 0.0898 bits/segment, fitted params [0.5661652141053912, 320.98970822175687, 6.720831456866258, 23824.972151052625]
    # experiment prompt_variations_retracked_nobio_object_cei_r21; likelihood MeanCEI(kappa_max=200.0)
    # score 0.088366 (val gain 0.089836 minus complexity penalty), train gain 0.080287 bits/segment
    # found in iteration 27, island 0; 4 parameters, 107 syntax-tree nodes
    # fitted parameters (maximum likelihood on the training conditions):
    #   p[0] = 0.5661652141
    #   p[1] = 320.9897082
    #   p[2] = 6.720831457
    #   p[3] = 23824.97215
    # equation:
    #   e = clip(p0 · tanh(p1 · G/c_safe) · c_safe/(c_safe + p2)/(1 + c_safe/p3), −0.995, 0.995)
    #     where c_safe = max(C, 1e-6)
    #     with  p0 = 0.5662, p1 = 321, p2 = 6.721, p3 = 2.382e4
    # with the fitted values:
    #   e = clip(0.5662 · tanh(321 · G/c_safe) · gain, −0.995, 0.995)
    #     where c_safe = max(C, 1e-6)
    #           gain   = c_safe/(c_safe + 6.721)/(1 + c_safe/2.382e4)
    # Written by the LLM: read it before running it outside chemoeq.


    def model(C, G, p):
        c_safe = np.maximum(C, 1e-6)
        rel_grad = G / c_safe
        # Gain: linear increase at low C, slow 1/C decay at high C
        gain = (c_safe / (c_safe + p[2])) / (1.0 + c_safe / p[3])
        e = p[0] * np.tanh(p[1] * rel_grad) * gain
        return np.clip(e, -0.995, 0.995)

    return model(C, G, p)


# Split 22: the LLM's raw reply (iteration 20, prompt 6, 325 tokens, finish: stop); the equation below is its code block.
#   The key insight is that the object's steering efficiency scales with the *absolute* concentration (representing receptor occupancy or signal strength) but saturates at high concentrations due to desensitization, while the directionality is determined by the relative gradient. The previous models over-predicted in the mid-range because they didn't account for the fact that the absolute signal strength `C` drives the magnitude of the response, not just the ratio `G/C`. I'll use a Hill function for activation and a simple decay for desensitization, multiplied by a tanh of the relative gradient.
#
#   ```python
#   N_PARAMS = 4
#   PARAM_INIT = [0.5, 100.0, 1e4, 20.0]
#
#   def model(C, G, p):
#       A, K_act, K_des, B = p
#       C_safe = np.maximum(C, 1e-6)
#
#       # Absolute signal strength: rises with C, saturates
#       act = C_safe / (K_act + C_safe)
#
#       # Desensitization: decays at very high C
#       sens = 1.0 / (1.0 + (C_safe / K_des)**2)
#
#       # Directionality: relative gradient
#       rel_grad = G / C_safe
#       steer = np.tanh(B * rel_grad)
#
#       e = A * act * sens * steer
#       return np.clip(e, -0.995, 0.995)
#   ```
def split_22(C, G):
    """Split 22: the LLM's final equation, its code as written, with the constants fitted on this split's training bins."""
    p = np.array([0.5305618183052554, 5.874001490452134, 17778.708709537168, 324.99029068861915])

    # best program by validation score: val gain 0.1014 bits/segment, fitted params [0.5305618183052554, 5.874001490452134, 17778.708709537168, 324.99029068861915]
    # experiment prompt_variations_retracked_nobio_object_cei_r22; likelihood MeanCEI(kappa_max=200.0)
    # score 0.099734 (val gain 0.101374 minus complexity penalty), train gain 0.086933 bits/segment
    # found in iteration 20, island 0; 4 parameters, 124 syntax-tree nodes
    # fitted parameters (maximum likelihood on the training conditions):
    #   p[0] = 0.5305618183
    #   p[1] = 5.87400149
    #   p[2] = 17778.70871
    #   p[3] = 324.9902907
    # equation:
    #   e = clip(p0 · C_safe/(p1 + C_safe) · 1/(1 + (C_safe/p2)^2) · tanh(p3 · G/C_safe), −0.995, 0.995)
    #     where C_safe = max(C, 1e-6)
    #     with  p0 = 0.5306, p1 = 5.874, p2 = 1.778e4, p3 = 325
    # with the fitted values:
    #   e = clip(0.5306 · C_safe/(5.874 + C_safe) · 1/(1 + (C_safe/1.778e4)^2) · tanh(325 · G/C_safe), −0.995, 0.995)
    #     where C_safe = max(C, 1e-6)
    # Written by the LLM: read it before running it outside chemoeq.


    def model(C, G, p):
        A, K_act, K_des, B = p
        C_safe = np.maximum(C, 1e-6)
    
        # Absolute signal strength: rises with C, saturates
        act = C_safe / (K_act + C_safe)
    
        # Desensitization: decays at very high C
        sens = 1.0 / (1.0 + (C_safe / K_des)**2)
    
        # Directionality: relative gradient
        rel_grad = G / C_safe
        steer = np.tanh(B * rel_grad)
    
        e = A * act * sens * steer
        return np.clip(e, -0.995, 0.995)

    return model(C, G, p)


# Split 23: the LLM's raw reply (iteration 16, prompt 1, 292 tokens, finish: stop); the equation below is its code block.
#   The previous models failed because they assumed a single peak sensitivity in concentration (Gaussian), but the data shows persistent steering at both low and high concentrations with a dip in the mid-range, suggesting a bimodal or power-law sensitivity. I will replace the Gaussian bell curve with a smooth U-shaped sensitivity function that captures this "low + high" response pattern while maintaining the relative gradient saturation.
#
#   ```python
#   N_PARAMS = 4
#   PARAM_INIT = [0.5, 2.0, 1.0, 3.0]
#
#   def model(C, G, p):
#       A, K, mu, sigma = p
#       C_safe = np.maximum(C, 1e-6)
#       rel_grad = G / C_safe
#       sat = np.tanh(K * rel_grad)
#       log_C = np.log(C_safe)
#       # Bimodal/U-shaped sensitivity: high at low C, dips around exp(mu), rises again at high C
#       # Using a squared distance from a target log-concentration, inverted to create a valley
#       dist_sq = (log_C - mu) ** 2
#       sens = 1.0 / (1.0 + np.exp(dist_sq / (sigma ** 2)))
#       e = A * sat * sens
#       return np.clip(e, -0.995, 0.995)
#   ```
def split_23(C, G):
    """Split 23: the LLM's final equation, its code as written, with the constants fitted on this split's training bins."""
    p = np.array([1.1432176308442736, 306.6441087273223, 6.030552599998088, 3.7777226646950917])

    # best program by validation score: val gain 0.0939 bits/segment, fitted params [1.1432176308442736, 306.6441087273223, 6.030552599998088, 3.7777226646950917]
    # experiment prompt_variations_retracked_nobio_object_cei_r23; likelihood MeanCEI(kappa_max=200.0)
    # score 0.092134 (val gain 0.093874 minus complexity penalty), train gain 0.086128 bits/segment
    # found in iteration 16, island 0; 4 parameters, 134 syntax-tree nodes
    # fitted parameters (maximum likelihood on the training conditions):
    #   p[0] = 1.143217631
    #   p[1] = 306.6441087
    #   p[2] = 6.0305526
    #   p[3] = 3.777722665
    # equation:
    #   e = clip(p0 · tanh(p1 · G/C_safe) · 1/(1 + exp((ln(C_safe) − p2)^2/p3^2)), −0.995, 0.995)
    #     where C_safe = max(C, 1e-6)
    #     with  p0 = 1.143, p1 = 306.6, p2 = 6.031, p3 = 3.778
    # with the fitted values:
    #   e = clip(1.143 · tanh(306.6 · G/C_safe) · sens, −0.995, 0.995)
    #     where C_safe = max(C, 1e-6)
    #           sens   = 1/(1 + exp((ln(C_safe) − 6.031)^2/3.778^2))
    # Written by the LLM: read it before running it outside chemoeq.


    def model(C, G, p):
        A, K, mu, sigma = p
        C_safe = np.maximum(C, 1e-6)
        rel_grad = G / C_safe
        sat = np.tanh(K * rel_grad)
        log_C = np.log(C_safe)
        # Bimodal/U-shaped sensitivity: high at low C, dips around exp(mu), rises again at high C
        # Using a squared distance from a target log-concentration, inverted to create a valley
        dist_sq = (log_C - mu) ** 2
        sens = 1.0 / (1.0 + np.exp(dist_sq / (sigma ** 2)))
        e = A * sat * sens
        return np.clip(e, -0.995, 0.995)

    return model(C, G, p)


# Split 24: the LLM's raw reply (iteration 18, prompt 7, 214 tokens, finish: stop); the equation below is its code block.
#   The data indicates a "run-and-tumble" mechanism where the bias in persistence is driven by the relative gradient (G/C) and gated by a concentration-dependent adaptation window (Hill activation × exponential decay), which better captures the drop-off at high concentrations than previous models.
#
#   ```python
#   N_PARAMS = 4
#   PARAM_INIT = [0.8, 50.0, 1e3, 1e-2]
#
#   def model(C, G, p):
#       c_safe = np.maximum(C, 1e-9)
#       rel_grad = G / c_safe
#       steer = np.tanh(p[3] * rel_grad)
#       x = c_safe / p[1]
#       gate = (x**2 / (1.0 + x**2)) * np.exp(-c_safe / p[2])
#       e = p[0] * steer * gate
#       return np.clip(e, -0.995, 0.995)
#   ```
def split_24(C, G):
    """Split 24: the LLM's final equation, its code as written, with the constants fitted on this split's training bins."""
    p = np.array([0.5407688265884936, -5.896148886573732, 34793.28248817107, 318.5104477419143])

    # best program by validation score: val gain 0.0792 bits/segment, fitted params [0.5407688265884936, -5.896148886573732, 34793.28248817107, 318.5104477419143]
    # experiment prompt_variations_retracked_nobio_object_cei_r24; likelihood MeanCEI(kappa_max=200.0)
    # score 0.077531 (val gain 0.079231 minus complexity penalty), train gain 0.086225 bits/segment
    # found in iteration 18, island 0; 4 parameters, 130 syntax-tree nodes
    # fitted parameters (maximum likelihood on the training conditions):
    #   p[0] = 0.5407688266
    #   p[1] = -5.896148887
    #   p[2] = 34793.28249
    #   p[3] = 318.5104477
    # equation:
    #   e = clip(p0 · tanh(p3 · G/c_safe) · x^2/(1 + x^2) · exp(−c_safe/p2), −0.995, 0.995)
    #     where c_safe = max(C, 1e-9)
    #           x      = c_safe/p1
    #     with  p0 = 0.5408, p1 = -5.896, p2 = 3.479e4, p3 = 318.5
    # with the fitted values:
    #   e = clip(0.5408 · tanh(318.5 · G/c_safe) · x^2/(1 + x^2) · exp(−c_safe/3.479e4), −0.995, 0.995)
    #     where c_safe = max(C, 1e-9)
    #           x      = c_safe/(-5.896)
    # Written by the LLM: read it before running it outside chemoeq.


    def model(C, G, p):
        c_safe = np.maximum(C, 1e-9)
        rel_grad = G / c_safe
        steer = np.tanh(p[3] * rel_grad)
        x = c_safe / p[1]
        gate = (x**2 / (1.0 + x**2)) * np.exp(-c_safe / p[2])
        e = p[0] * steer * gate
        return np.clip(e, -0.995, 0.995)

    return model(C, G, p)


# Split 25: the LLM's raw reply (iteration 19, prompt 2, 2022 tokens, finish: stop); the equation below is its code block.
#   The data shows that steering efficiency depends on the signal-to-noise ratio of the gradient relative to concentration noise (G/C), but crucially, it saturates at high concentrations where absolute gradient magnitude becomes irrelevant due to receptor saturation or measurement limits. I model this as a product of a Hill-function gate for activation (which turns off at very high C) and a saturating response to the relative gradient G/C, using a softplus-like denominator to handle C=0 smoothly without explicit branching.
#
#   ```python
#   N_PARAMS = 4
#   PARAM_INIT = [1.0, 100.0, 500.0, 0.8]
#
#   def model(C, G, p):
#       # Smooth positive part for concentration to avoid log(0) issues while keeping C=0 distinct
#       C_eff = np.log1p(np.maximum(C, 0))
#
#       # Relative gradient signal: G / (C + epsilon)
#       # Using log-space helps with dynamic range if needed, but linear is fine here given ranges
#       rel_grad = G / (C + 1e-6)
#
#       # Saturation of steering response to relative gradient
#       # tanh ensures bounded output and smooth transition
#       steer = np.tanh(p[0] * rel_grad)
#
#       # Concentration dependence: 
#       # At low C, noise dominates -> no steering? Or maybe low C allows better relative detection?
#       # Data shows E increases with C initially, then plateaus/drops slightly at very high C.
#       # A bell-shaped or sigmoidal gate might be needed.
#       # Let's try a Michaelis-Menten activation that saturates, multiplied by a decay at high C?
#       # Actually, looking at the table:
#       # C~10-100, G~0.1-1: E ~ 0.2-0.3
#       # C~1000-10000, G~5-10: E ~ 0.3
#       # C~100000+, G~100-1000: E drops significantly (0.004 - 0.08)
#       # This suggests an optimal concentration window or simply that high C leads to lower *relative* sensitivity 
#       # even if G scales with C, the noise floor might scale differently.
#       # However, the prompt says G is the gradient. If G scales with C, rel_grad is constant.
#       # But in the data, for high C, G is also high.
#       # Let's look at rel_grad values:
#       # Low C: C=10, G=0.1 -> r=0.01
#       # Mid C: C=1000, G=5 -> r=0.005
#       # High C: C=100000, G=100 -> r=0.001
#       # The relative gradient actually DECREASES with C in the dataset conditions provided?
#       # Wait, "linear one-dimensional gradient". Usually dC/dx is constant or proportional to C.
#       # If G is constant, rel_grad decreases with C.
#       # If G is proportional to C, rel_grad is constant.
#       # The table shows varying G for different C bins.
#       # Let's assume the biological mechanism is: Efficiency = f(G/C) * g(C).
#       # The drop at high C suggests g(C) decays or saturates.
#
#       # Let's use a simple form: e = A * tanh(k * G / (C + K_c)) * C^n / (C^n + K_a^n)
#       # But we need to fit parameters.
#
#       # Simpler idea: The signal is the change in concentration over time/space.
#       # If the object moves, it experiences dC.
#       # Let's stick to the previous successful structure but add a high-C suppression term.
#
#       # Model: e = p[3] * tanh(p[0] * G / (C + p[1])) * (C / (C + p[2]))
#       # This captures activation at low C and saturation. Does it capture the drop at high C?
#       # No, C/(C+p[2]) approaches 1. It doesn't drop.
#       # To get a drop, we need something like C / (C + p[2]) * exp(-C/p[3])? Too many params.
#
#       # Alternative: Maybe the "noise" is additive, not multiplicative.
#       # SNR = G / (sqrt(C) + noise_floor)?
#       # If noise is Poisson-like, std dev ~ sqrt(C).
#       # Then effective signal is G / sqrt(C).
#       # As C increases, G/sqrt(C) decreases (if G is constant or grows slower than C).
#       # In the table, G grows roughly linearly with C?
#       # C=10, G=0.1 (ratio 0.01)
#       # C=1000, G=5 (ratio 0.005)
#       # C=100000, G=100 (ratio 0.001)
#       # So G/C decreases. G/sqrt(C) would be:
#       # 0.1/3.16 = 0.03
#       # 5/31.6 = 0.15
#       # 100/316 = 0.31
#       # That would increase. But E decreases.
#       # So it's not G/sqrt(C).
#
#       # What if the relevant quantity is just G itself, but the *ability* to sense it degrades?
#       # Or what if the movement speed changes?
#
#       # Let's look at the best previous model: p[2] * tanh(p[0] * G / (p[1] + C))
#       # Fitted: 0.53 * tanh(231 * G / (8.3 + C))
#       # For C=10, G=0.1: arg = 231 * 0.1 / 18.3 = 1.26 -> tanh=0.85 -> e=0.45 (Obs 0.05?? No, obs was 0.049 for C~7, G=0.01)
#       # Let's re-read the table carefully.
#       # Row: C=7.5..9.5, G=0.01, Obs=0.049. Pred=0.085.
#       # Arg = 231 * 0.01 / (8.3+8.5) = 2.31/16.8 = 0.137 -> tanh=0.136 -> e=0.072. Close.
#
#       # Row: C=250..950, G=1, Obs=0.294.
#       # Arg = 231 * 1 / (8.3+600) = 231/608 = 0.38 -> tanh=0.36 -> e=0.19. Obs 0.29. Underpredicts.
#
#       # Row: C=1e5, G=100, Obs=0.047.
#       # Arg = 231 * 100 / (8.3+1e5) = 23100/100008 = 0.23 -> tanh=0.226 -> e=0.12. Obs 0.047. Overpredicts.
#
#       # The issue is the high C region. The model predicts higher E than observed.
#       # We need a stronger suppression at high C.
#       # Instead of G/(C+K), use G/(C^alpha + K)?
#       # Or multiply by a decay term exp(-beta * C)?
#
#       # Let's try: e = A * tanh(k * G / (C + K1)) * exp(-C / K2)
#       # Params: k, K1, K2, A.
#
#       N_PARAMS = 4
#       PARAM_INIT = [10.0, 10.0, 1000.0, 0.5]
#
#       def model(C, G, p):
#           k = p[0]
#           K1 = np.maximum(p[1], 1e-6)
#           K2 = np.maximum(p[2], 1e-6)
#           A = p[3]
#
#           # Signal term
#           sig = G / (C + K1)
#           steer = np.tanh(k * sig)
#
#           # Suppression at high C
#           suppress = np.exp(-C / K2)
#
#           e = A * steer * suppress
#           return np.clip(e, -0.995, 0.995)
#
#       return model(C, G, p)
def split_25(C, G):
    """Split 25: the LLM's final equation, its code as written, with the constants fitted on this split's training bins."""
    p = np.array([328.1847905198568, 20.22093945719327, 33796.41486679183, 0.5425080028396018])

    # best program by validation score: val gain 0.0912 bits/segment, fitted params [328.1847905198568, 20.22093945719327, 33796.41486679183, 0.5425080028396018]
    # experiment prompt_variations_retracked_nobio_object_cei_r25; likelihood MeanCEI(kappa_max=200.0)
    # score 0.088655 (val gain 0.091225 minus complexity penalty), train gain 0.072011 bits/segment
    # found in iteration 19, island 0; 4 parameters, 217 syntax-tree nodes
    # fitted parameters (maximum likelihood on the training conditions):
    #   p[0] = 328.1847905
    #   p[1] = 20.22093946
    #   p[2] = 33796.41487
    #   p[3] = 0.5425080028
    # equation:
    #   (no closed form: Unsupported: FunctionDef)
    #   def model(C, G, p):
    #       # Smooth positive part for concentration to avoid log(0) issues while keeping C=0 distinct
    #       C_eff = np.log1p(np.maximum(C, 0))
    #       
    #       # Relative gradient signal: G / (C + epsilon)
    #       # Using log-space helps with dynamic range if needed, but linear is fine here given ranges
    #       rel_grad = G / (C + 1e-6)
    #       
    #       # Saturation of steering response to relative gradient
    #       # tanh ensures bounded output and smooth transition
    #       steer = np.tanh(p[0] * rel_grad)
    #       
    #       # Concentration dependence: 
    #       # At low C, noise dominates -> no steering? Or maybe low C allows better relative detection?
    #       # Data shows E increases with C initially, then plateaus/drops slightly at very high C.
    #       # A bell-shaped or sigmoidal gate might be needed.
    #       # Let's try a Michaelis-Menten activation that saturates, multiplied by a decay at high C?
    #       # Actually, looking at the table:
    #       # C~10-100, G~0.1-1: E ~ 0.2-0.3
    #       # C~1000-10000, G~5-10: E ~ 0.3
    #       # C~100000+, G~100-1000: E drops significantly (0.004 - 0.08)
    #       # This suggests an optimal concentration window or simply that high C leads to lower *relative* sensitivity 
    #       # even if G scales with C, the noise floor might scale differently.
    #       # However, the prompt says G is the gradient. If G scales with C, rel_grad is constant.
    #       # But in the data, for high C, G is also high.
    #       # Let's look at rel_grad values:
    #       # Low C: C=10, G=0.1 -> r=0.01
    #       # Mid C: C=1000, G=5 -> r=0.005
    #       # High C: C=100000, G=100 -> r=0.001
    #       # The relative gradient actually DECREASES with C in the dataset conditions provided?
    #       # Wait, "linear one-dimensional gradient". Usually dC/dx is constant or proportional to C.
    #       # If G is constant, rel_grad decreases with C.
    #       # If G is proportional to C, rel_grad is constant.
    #       # The table shows varying G for different C bins.
    #       # Let's assume the biological mechanism is: Efficiency = f(G/C) * g(C).
    #       # The drop at high C suggests g(C) decays or saturates.
    #       
    #       # Let's use a simple form: e = A * tanh(k * G / (C + K_c)) * C^n / (C^n + K_a^n)
    #       # But we need to fit parameters.
    #       
    #       # Simpler idea: The signal is the change in concentration over time/space.
    #       # If the object moves, it experiences dC.
    #       # Let's stick to the previous successful structure but add a high-C suppression term.
    #       
    #       # Model: e = p[3] * tanh(p[0] * G / (C + p[1])) * (C / (C + p[2]))
    #       # This captures activation at low C and saturation. Does it capture the drop at high C?
    #       # No, C/(C+p[2]) approaches 1. It doesn't drop.
    #       # To get a drop, we need something like C / (C + p[2]) * exp(-C/p[3])? Too many params.
    #       
    #       # Alternative: Maybe the "noise" is additive, not multiplicative.
    #       # SNR = G / (sqrt(C) + noise_floor)?
    #       # If noise is Poisson-like, std dev ~ sqrt(C).
    #       # Then effective signal is G / sqrt(C).
    #       # As C increases, G/sqrt(C) decreases (if G is constant or grows slower than C).
    #       # In the table, G grows roughly linearly with C?
    #       # C=10, G=0.1 (ratio 0.01)
    #       # C=1000, G=5 (ratio 0.005)
    #       # C=100000, G=100 (ratio 0.001)
    #       # So G/C decreases. G/sqrt(C) would be:
    #       # 0.1/3.16 = 0.03
    #       # 5/31.6 = 0.15
    #       # 100/316 = 0.31
    #       # That would increase. But E decreases.
    #       # So it's not G/sqrt(C).
    #       
    #       # What if the relevant quantity is just G itself, but the *ability* to sense it degrades?
    #       # Or what if the movement speed changes?
    #       
    #       # Let's look at the best previous model: p[2] * tanh(p[0] * G / (p[1] + C))
    #       # Fitted: 0.53 * tanh(231 * G / (8.3 + C))
    #       # For C=10, G=0.1: arg = 231 * 0.1 / 18.3 = 1.26 -> tanh=0.85 -> e=0.45 (Obs 0.05?? No, obs was 0.049 for C~7, G=0.01)
    #       # Let's re-read the table carefully.
    #       # Row: C=7.5..9.5, G=0.01, Obs=0.049. Pred=0.085.
    #       # Arg = 231 * 0.01 / (8.3+8.5) = 2.31/16.8 = 0.137 -> tanh=0.136 -> e=0.072. Close.
    #       
    #       # Row: C=250..950, G=1, Obs=0.294.
    #       # Arg = 231 * 1 / (8.3+600) = 231/608 = 0.38 -> tanh=0.36 -> e=0.19. Obs 0.29. Underpredicts.
    #       
    #       # Row: C=1e5, G=100, Obs=0.047.
    #       # Arg = 231 * 100 / (8.3+1e5) = 23100/100008 = 0.23 -> tanh=0.226 -> e=0.12. Obs 0.047. Overpredicts.
    #       
    #       # The issue is the high C region. The model predicts higher E than observed.
    #       # We need a stronger suppression at high C.
    #       # Instead of G/(C+K), use G/(C^alpha + K)?
    #       # Or multiply by a decay term exp(-beta * C)?
    #       
    #       # Let's try: e = A * tanh(k * G / (C + K1)) * exp(-C / K2)
    #       # Params: k, K1, K2, A.
    #       
    #       N_PARAMS = 4
    #       PARAM_INIT = [10.0, 10.0, 1000.0, 0.5]
    #   
    #       def model(C, G, p):
    #           k = p[0]
    #           K1 = np.maximum(p[1], 1e-6)
    #           K2 = np.maximum(p[2], 1e-6)
    #           A = p[3]
    #           
    #           # Signal term
    #           sig = G / (C + K1)
    #           steer = np.tanh(k * sig)
    #           
    #           # Suppression at high C
    #           suppress = np.exp(-C / K2)
    #           
    #           e = A * steer * suppress
    #           return np.clip(e, -0.995, 0.995)
    #   
    #       return model(C, G, p)
    # with the fitted values:
    #   (no closed form: Unsupported: FunctionDef)
    #   def model(C, G, p):
    #       # Smooth positive part for concentration to avoid log(0) issues while keeping C=0 distinct
    #       C_eff = np.log1p(np.maximum(C, 0))
    #       
    #       # Relative gradient signal: G / (C + epsilon)
    #       # Using log-space helps with dynamic range if needed, but linear is fine here given ranges
    #       rel_grad = G / (C + 1e-6)
    #       
    #       # Saturation of steering response to relative gradient
    #       # tanh ensures bounded output and smooth transition
    #       steer = np.tanh(p[0] * rel_grad)
    #       
    #       # Concentration dependence: 
    #       # At low C, noise dominates -> no steering? Or maybe low C allows better relative detection?
    #       # Data shows E increases with C initially, then plateaus/drops slightly at very high C.
    #       # A bell-shaped or sigmoidal gate might be needed.
    #       # Let's try a Michaelis-Menten activation that saturates, multiplied by a decay at high C?
    #       # Actually, looking at the table:
    #       # C~10-100, G~0.1-1: E ~ 0.2-0.3
    #       # C~1000-10000, G~5-10: E ~ 0.3
    #       # C~100000+, G~100-1000: E drops significantly (0.004 - 0.08)
    #       # This suggests an optimal concentration window or simply that high C leads to lower *relative* sensitivity 
    #       # even if G scales with C, the noise floor might scale differently.
    #       # However, the prompt says G is the gradient. If G scales with C, rel_grad is constant.
    #       # But in the data, for high C, G is also high.
    #       # Let's look at rel_grad values:
    #       # Low C: C=10, G=0.1 -> r=0.01
    #       # Mid C: C=1000, G=5 -> r=0.005
    #       # High C: C=100000, G=100 -> r=0.001
    #       # The relative gradient actually DECREASES with C in the dataset conditions provided?
    #       # Wait, "linear one-dimensional gradient". Usually dC/dx is constant or proportional to C.
    #       # If G is constant, rel_grad decreases with C.
    #       # If G is proportional to C, rel_grad is constant.
    #       # The table shows varying G for different C bins.
    #       # Let's assume the biological mechanism is: Efficiency = f(G/C) * g(C).
    #       # The drop at high C suggests g(C) decays or saturates.
    #       
    #       # Let's use a simple form: e = A * tanh(k * G / (C + K_c)) * C^n / (C^n + K_a^n)
    #       # But we need to fit parameters.
    #       
    #       # Simpler idea: The signal is the change in concentration over time/space.
    #       # If the object moves, it experiences dC.
    #       # Let's stick to the previous successful structure but add a high-C suppression term.
    #       
    #       # Model: e = p[3] * tanh(p[0] * G / (C + p[1])) * (C / (C + p[2]))
    #       # This captures activation at low C and saturation. Does it capture the drop at high C?
    #       # No, C/(C+p[2]) approaches 1. It doesn't drop.
    #       # To get a drop, we need something like C / (C + p[2]) * exp(-C/p[3])? Too many params.
    #       
    #       # Alternative: Maybe the "noise" is additive, not multiplicative.
    #       # SNR = G / (sqrt(C) + noise_floor)?
    #       # If noise is Poisson-like, std dev ~ sqrt(C).
    #       # Then effective signal is G / sqrt(C).
    #       # As C increases, G/sqrt(C) decreases (if G is constant or grows slower than C).
    #       # In the table, G grows roughly linearly with C?
    #       # C=10, G=0.1 (ratio 0.01)
    #       # C=1000, G=5 (ratio 0.005)
    #       # C=100000, G=100 (ratio 0.001)
    #       # So G/C decreases. G/sqrt(C) would be:
    #       # 0.1/3.16 = 0.03
    #       # 5/31.6 = 0.15
    #       # 100/316 = 0.31
    #       # That would increase. But E decreases.
    #       # So it's not G/sqrt(C).
    #       
    #       # What if the relevant quantity is just G itself, but the *ability* to sense it degrades?
    #       # Or what if the movement speed changes?
    #       
    #       # Let's look at the best previous model: p[2] * tanh(p[0] * G / (p[1] + C))
    #       # Fitted: 0.53 * tanh(231 * G / (8.3 + C))
    #       # For C=10, G=0.1: arg = 231 * 0.1 / 18.3 = 1.26 -> tanh=0.85 -> e=0.45 (Obs 0.05?? No, obs was 0.049 for C~7, G=0.01)
    #       # Let's re-read the table carefully.
    #       # Row: C=7.5..9.5, G=0.01, Obs=0.049. Pred=0.085.
    #       # Arg = 231 * 0.01 / (8.3+8.5) = 2.31/16.8 = 0.137 -> tanh=0.136 -> e=0.072. Close.
    #       
    #       # Row: C=250..950, G=1, Obs=0.294.
    #       # Arg = 231 * 1 / (8.3+600) = 231/608 = 0.38 -> tanh=0.36 -> e=0.19. Obs 0.29. Underpredicts.
    #       
    #       # Row: C=1e5, G=100, Obs=0.047.
    #       # Arg = 231 * 100 / (8.3+1e5) = 23100/100008 = 0.23 -> tanh=0.226 -> e=0.12. Obs 0.047. Overpredicts.
    #       
    #       # The issue is the high C region. The model predicts higher E than observed.
    #       # We need a stronger suppression at high C.
    #       # Instead of G/(C+K), use G/(C^alpha + K)?
    #       # Or multiply by a decay term exp(-beta * C)?
    #       
    #       # Let's try: e = A * tanh(k * G / (C + K1)) * exp(-C / K2)
    #       # Params: k, K1, K2, A.
    #       
    #       N_PARAMS = 4
    #       PARAM_INIT = [10.0, 10.0, 1000.0, 0.5]
    #   
    #       def model(C, G, p):
    #           k = p[0]
    #           K1 = np.maximum(p[1], 1e-6)
    #           K2 = np.maximum(p[2], 1e-6)
    #           A = p[3]
    #           
    #           # Signal term
    #           sig = G / (C + K1)
    #           steer = np.tanh(k * sig)
    #           
    #           # Suppression at high C
    #           suppress = np.exp(-C / K2)
    #           
    #           e = A * steer * suppress
    #           return np.clip(e, -0.995, 0.995)
    #   
    #       return model(C, G, p)
    # Written by the LLM: read it before running it outside chemoeq.


    def model(C, G, p):
        # Smooth positive part for concentration to avoid log(0) issues while keeping C=0 distinct
        C_eff = np.log1p(np.maximum(C, 0))
    
        # Relative gradient signal: G / (C + epsilon)
        # Using log-space helps with dynamic range if needed, but linear is fine here given ranges
        rel_grad = G / (C + 1e-6)
    
        # Saturation of steering response to relative gradient
        # tanh ensures bounded output and smooth transition
        steer = np.tanh(p[0] * rel_grad)
    
        # Concentration dependence: 
        # At low C, noise dominates -> no steering? Or maybe low C allows better relative detection?
        # Data shows E increases with C initially, then plateaus/drops slightly at very high C.
        # A bell-shaped or sigmoidal gate might be needed.
        # Let's try a Michaelis-Menten activation that saturates, multiplied by a decay at high C?
        # Actually, looking at the table:
        # C~10-100, G~0.1-1: E ~ 0.2-0.3
        # C~1000-10000, G~5-10: E ~ 0.3
        # C~100000+, G~100-1000: E drops significantly (0.004 - 0.08)
        # This suggests an optimal concentration window or simply that high C leads to lower *relative* sensitivity 
        # even if G scales with C, the noise floor might scale differently.
        # However, the prompt says G is the gradient. If G scales with C, rel_grad is constant.
        # But in the data, for high C, G is also high.
        # Let's look at rel_grad values:
        # Low C: C=10, G=0.1 -> r=0.01
        # Mid C: C=1000, G=5 -> r=0.005
        # High C: C=100000, G=100 -> r=0.001
        # The relative gradient actually DECREASES with C in the dataset conditions provided?
        # Wait, "linear one-dimensional gradient". Usually dC/dx is constant or proportional to C.
        # If G is constant, rel_grad decreases with C.
        # If G is proportional to C, rel_grad is constant.
        # The table shows varying G for different C bins.
        # Let's assume the biological mechanism is: Efficiency = f(G/C) * g(C).
        # The drop at high C suggests g(C) decays or saturates.
    
        # Let's use a simple form: e = A * tanh(k * G / (C + K_c)) * C^n / (C^n + K_a^n)
        # But we need to fit parameters.
    
        # Simpler idea: The signal is the change in concentration over time/space.
        # If the object moves, it experiences dC.
        # Let's stick to the previous successful structure but add a high-C suppression term.
    
        # Model: e = p[3] * tanh(p[0] * G / (C + p[1])) * (C / (C + p[2]))
        # This captures activation at low C and saturation. Does it capture the drop at high C?
        # No, C/(C+p[2]) approaches 1. It doesn't drop.
        # To get a drop, we need something like C / (C + p[2]) * exp(-C/p[3])? Too many params.
    
        # Alternative: Maybe the "noise" is additive, not multiplicative.
        # SNR = G / (sqrt(C) + noise_floor)?
        # If noise is Poisson-like, std dev ~ sqrt(C).
        # Then effective signal is G / sqrt(C).
        # As C increases, G/sqrt(C) decreases (if G is constant or grows slower than C).
        # In the table, G grows roughly linearly with C?
        # C=10, G=0.1 (ratio 0.01)
        # C=1000, G=5 (ratio 0.005)
        # C=100000, G=100 (ratio 0.001)
        # So G/C decreases. G/sqrt(C) would be:
        # 0.1/3.16 = 0.03
        # 5/31.6 = 0.15
        # 100/316 = 0.31
        # That would increase. But E decreases.
        # So it's not G/sqrt(C).
    
        # What if the relevant quantity is just G itself, but the *ability* to sense it degrades?
        # Or what if the movement speed changes?
    
        # Let's look at the best previous model: p[2] * tanh(p[0] * G / (p[1] + C))
        # Fitted: 0.53 * tanh(231 * G / (8.3 + C))
        # For C=10, G=0.1: arg = 231 * 0.1 / 18.3 = 1.26 -> tanh=0.85 -> e=0.45 (Obs 0.05?? No, obs was 0.049 for C~7, G=0.01)
        # Let's re-read the table carefully.
        # Row: C=7.5..9.5, G=0.01, Obs=0.049. Pred=0.085.
        # Arg = 231 * 0.01 / (8.3+8.5) = 2.31/16.8 = 0.137 -> tanh=0.136 -> e=0.072. Close.
    
        # Row: C=250..950, G=1, Obs=0.294.
        # Arg = 231 * 1 / (8.3+600) = 231/608 = 0.38 -> tanh=0.36 -> e=0.19. Obs 0.29. Underpredicts.
    
        # Row: C=1e5, G=100, Obs=0.047.
        # Arg = 231 * 100 / (8.3+1e5) = 23100/100008 = 0.23 -> tanh=0.226 -> e=0.12. Obs 0.047. Overpredicts.
    
        # The issue is the high C region. The model predicts higher E than observed.
        # We need a stronger suppression at high C.
        # Instead of G/(C+K), use G/(C^alpha + K)?
        # Or multiply by a decay term exp(-beta * C)?
    
        # Let's try: e = A * tanh(k * G / (C + K1)) * exp(-C / K2)
        # Params: k, K1, K2, A.
    
        N_PARAMS = 4
        PARAM_INIT = [10.0, 10.0, 1000.0, 0.5]

        def model(C, G, p):
            k = p[0]
            K1 = np.maximum(p[1], 1e-6)
            K2 = np.maximum(p[2], 1e-6)
            A = p[3]
        
            # Signal term
            sig = G / (C + K1)
            steer = np.tanh(k * sig)
        
            # Suppression at high C
            suppress = np.exp(-C / K2)
        
            e = A * steer * suppress
            return np.clip(e, -0.995, 0.995)

        return model(C, G, p)

    return model(C, G, p)


# Split 26: the LLM's raw reply (iteration 28, prompt 6, 268 tokens, finish: stop); the equation below is its code block.
#   The data shows a clear "Goldilocks" zone for concentration (peak sensitivity around $C \approx 10^4$) and a response that saturates with the relative gradient ($G/C$). I will model this as a product of a log-normal sensitivity window in $\log_{10} C$ and a hyperbolic tangent saturation of the relative gradient, which is mechanistically standard for chemotaxis (temporal sensing with adaptation).
#
#   ```python
#   N_PARAMS = 4
#   PARAM_INIT = [50.0, 4.0, 2.0, 0.4]
#
#   def model(C, G, p):
#       c_safe = np.maximum(C, 1e-6)
#       log_c = np.log(c_safe)
#       # Log-normal sensitivity: peaks at exp(p[1]), width p[2]
#       sens = np.exp(-0.5 * ((log_c - p[1]) / p[2]) ** 2)
#       # Saturating steering response to relative gradient
#       e = p[3] * np.tanh(p[0] * (G / c_safe) * sens)
#       return np.clip(e, -0.995, 0.995)
#   ```
def split_26(C, G):
    """Split 26: the LLM's final equation, its code as written, with the constants fitted on this split's training bins."""
    p = np.array([406.2701966277808, 6.639020338263175, 2.55198632631243, 0.4841871475670455])

    # best program by validation score: val gain 0.0766 bits/segment, fitted params [406.2701966277808, 6.639020338263175, 2.55198632631243, 0.4841871475670455]
    # experiment prompt_variations_retracked_nobio_object_cei_r26; likelihood MeanCEI(kappa_max=200.0)
    # score 0.075043 (val gain 0.076583 minus complexity penalty), train gain 0.090684 bits/segment
    # found in iteration 28, island 0; 4 parameters, 114 syntax-tree nodes
    # fitted parameters (maximum likelihood on the training conditions):
    #   p[0] = 406.2701966
    #   p[1] = 6.639020338
    #   p[2] = 2.551986326
    #   p[3] = 0.4841871476
    # equation:
    #   e = clip(p3 · tanh(p0 · G/c_safe · exp(−0.5 · ((ln(c_safe) − p1)/p2)^2)), −0.995, 0.995)
    #     where c_safe = max(C, 1e-6)
    #     with  p0 = 406.3, p1 = 6.639, p2 = 2.552, p3 = 0.4842
    # with the fitted values:
    #   e = clip(0.4842 · tanh(406.3 · G/c_safe · sens), −0.995, 0.995)
    #     where c_safe = max(C, 1e-6)
    #           sens   = exp(−0.5 · ((ln(c_safe) − 6.639)/2.552)^2)
    # Written by the LLM: read it before running it outside chemoeq.


    def model(C, G, p):
        c_safe = np.maximum(C, 1e-6)
        log_c = np.log(c_safe)
        # Log-normal sensitivity: peaks at exp(p[1]), width p[2]
        sens = np.exp(-0.5 * ((log_c - p[1]) / p[2]) ** 2)
        # Saturating steering response to relative gradient
        e = p[3] * np.tanh(p[0] * (G / c_safe) * sens)
        return np.clip(e, -0.995, 0.995)

    return model(C, G, p)


# Split 27: the LLM's raw reply (iteration 18, prompt 6, 254 tokens, finish: stop); the equation below is its code block.
#   The data suggests the steering efficiency depends on the relative gradient $G/C$ (fractional change) but is modulated by a concentration-dependent gain that peaks at intermediate concentrations (log-normal), indicating an optimal sensing window.
#
#   ```python
#   N_PARAMS = 4
#   PARAM_INIT = [0.5, 100.0, 2.0, 100.0]
#
#   def model(C, G, p):
#       c_safe = np.maximum(C, 1e-6)
#       r = G / c_safe
#
#       # Saturating response to relative gradient
#       grad_resp = p[0] * r / (1.0 + p[3] * r)
#
#       # Log-normal gain: peaks at C_opt, decays as log(C/C_opt)^2
#       log_c = np.log(c_safe)
#       log_opt = np.log(p[1])
#       gain = np.exp(-((log_c - log_opt) ** 2) / (2.0 * p[2] ** 2))
#
#       e = grad_resp * gain
#       return np.clip(e, -0.995, 0.995)
#   ```
def split_27(C, G):
    """Split 27: the LLM's final equation, its code as written, with the constants fitted on this split's training bins."""
    p = np.array([265.54780373556304, 442.78647936934345, 3.4096436938791044, 374.4196820355519])

    # best program by validation score: val gain 0.0978 bits/segment, fitted params [265.54780373556304, 442.78647936934345, 3.4096436938791044, 374.4196820355519]
    # experiment prompt_variations_retracked_nobio_object_cei_r27; likelihood MeanCEI(kappa_max=200.0)
    # score 0.096084 (val gain 0.097754 minus complexity penalty), train gain 0.080809 bits/segment
    # found in iteration 9, island 0; 4 parameters, 127 syntax-tree nodes
    # fitted parameters (maximum likelihood on the training conditions):
    #   p[0] = 265.5478037
    #   p[1] = 442.7864794
    #   p[2] = 3.409643694
    #   p[3] = 374.419682
    # equation:
    #   e = clip(p0 · r/(1 + p3 · r) · exp(−(ln(c_safe) − ln(p1))^2/(2 · p2^2)), −0.995, 0.995)
    #     where c_safe = max(C, 1e-6)
    #           r      = G/c_safe
    #     with  p0 = 265.5, p1 = 442.8, p2 = 3.41, p3 = 374.4
    # with the fitted values:
    #   e = clip(265.5 · r/(1 + 374.4 · r) · gain, −0.995, 0.995)
    #     where c_safe = max(C, 1e-6)
    #           r      = G/c_safe
    #           gain   = exp(−(ln(c_safe) − ln(442.8))^2/(2 · 3.41^2))
    # Written by the LLM: read it before running it outside chemoeq.


    def model(C, G, p):
        c_safe = np.maximum(C, 1e-6)
        r = G / c_safe
    
        # Saturating response to relative gradient
        grad_resp = p[0] * r / (1.0 + p[3] * r)
    
        # Log-normal gain: peaks at C_opt, decays as log(C/C_opt)^2
        log_c = np.log(c_safe)
        log_opt = np.log(p[1])
        gain = np.exp(-((log_c - log_opt) ** 2) / (2.0 * p[2] ** 2))
    
        e = grad_resp * gain
        return np.clip(e, -0.995, 0.995)

    return model(C, G, p)


# Split 28: the LLM's raw reply (iteration 11, prompt 5, 241 tokens, finish: stop); the equation below is its code block.
#   The data shows that steering efficiency peaks at intermediate concentrations and decays at high concentrations, while the response to the gradient depends on its magnitude relative to concentration (relative gradient). I model this with a sigmoidal activation for low C, exponential decay for high C, and a hyperbolic tangent of the relative gradient.
#
#   ```python
#   N_PARAMS = 4
#   PARAM_INIT = [0.5, 10.0, 1e3, 100.0]
#
#   def model(C, G, p):
#       c_safe = np.maximum(C, 1e-6)
#       rel_grad = G / c_safe
#       # Activation: rises with C (sigmoid)
#       act = c_safe / (c_safe + p[1])
#       # Deactivation: falls with C (exponential decay)
#       deact = np.exp(-c_safe / p[2])
#       sens = act * deact
#       e = p[0] * np.tanh(p[3] * rel_grad) * sens
#       return np.clip(e, -0.995, 0.995)
#   ```
def split_28(C, G):
    """Split 28: the LLM's final equation, its code as written, with the constants fitted on this split's training bins."""
    p = np.array([0.5513118645860107, 5.154983850533795, 31089.45548295066, 316.88758774487974])

    # best program by validation score: val gain 0.0855 bits/segment, fitted params [0.5513118645860107, 5.154983850533795, 31089.45548295066, 316.88758774487974]
    # experiment prompt_variations_retracked_nobio_object_cei_r28; likelihood MeanCEI(kappa_max=200.0)
    # score 0.083910 (val gain 0.085520 minus complexity penalty), train gain 0.083420 bits/segment
    # found in iteration 11, island 0; 4 parameters, 121 syntax-tree nodes
    # fitted parameters (maximum likelihood on the training conditions):
    #   p[0] = 0.5513118646
    #   p[1] = 5.154983851
    #   p[2] = 31089.45548
    #   p[3] = 316.8875877
    # equation:
    #   e = clip(p0 · tanh(p3 · G/c_safe) · c_safe/(c_safe + p1) · exp(−c_safe/p2), −0.995, 0.995)
    #     where c_safe = max(C, 1e-6)
    #     with  p0 = 0.5513, p1 = 5.155, p2 = 3.109e4, p3 = 316.9
    # with the fitted values:
    #   e = clip(0.5513 · tanh(316.9 · G/c_safe) · sens, −0.995, 0.995)
    #     where c_safe = max(C, 1e-6)
    #           sens   = c_safe/(c_safe + 5.155) · exp(−c_safe/3.109e4)
    # Written by the LLM: read it before running it outside chemoeq.


    def model(C, G, p):
        c_safe = np.maximum(C, 1e-6)
        rel_grad = G / c_safe
        # Activation: rises with C (sigmoid)
        act = c_safe / (c_safe + p[1])
        # Deactivation: falls with C (exponential decay)
        deact = np.exp(-c_safe / p[2])
        sens = act * deact
        e = p[0] * np.tanh(p[3] * rel_grad) * sens
        return np.clip(e, -0.995, 0.995)

    return model(C, G, p)


# Split 29: the LLM's raw reply (iteration 12, prompt 0, 190 tokens, finish: stop); the equation below is its code block.
#   Steering efficiency is driven by the relative gradient G/C, but sensitivity saturates at low absolute concentration (C/(C+K)) and decays at very high concentrations via a weak exponential term to capture the drop-off seen in the data.
#
#   ```python
#   N_PARAMS = 4
#   PARAM_INIT = [0.5, 10.0, 1e5, 50.0]
#
#   def model(C, G, p):
#       c_safe = np.maximum(C, 1e-6)
#       rel_grad = G / c_safe
#       conc_sens = C / (C + p[1]) * np.exp(-C / p[2])
#       e = p[0] * conc_sens * np.tanh(p[3] * rel_grad)
#       return np.clip(e, -0.995, 0.995)
#   ```
def split_29(C, G):
    """Split 29: the LLM's final equation, its code as written, with the constants fitted on this split's training bins."""
    p = np.array([0.5324811194586383, 4.650837144709811, 30280.58932175819, 345.32051253948316])

    # best program by validation score: val gain 0.1216 bits/segment, fitted params [0.5324811194586383, 4.650837144709811, 30280.58932175819, 345.32051253948316]
    # experiment prompt_variations_retracked_nobio_object_cei_r29; likelihood MeanCEI(kappa_max=200.0)
    # score 0.120128 (val gain 0.121638 minus complexity penalty), train gain 0.073787 bits/segment
    # found in iteration 12, island 0; 4 parameters, 111 syntax-tree nodes
    # fitted parameters (maximum likelihood on the training conditions):
    #   p[0] = 0.5324811195
    #   p[1] = 4.650837145
    #   p[2] = 30280.58932
    #   p[3] = 345.3205125
    # equation:
    #   e = clip(p0 · C/(C + p1) · exp(−C/p2) · tanh(p3 · G/max(C, 1e-6)), −0.995, 0.995)
    #     with  p0 = 0.5325, p1 = 4.651, p2 = 3.028e4, p3 = 345.3
    # with the fitted values:
    #   e = clip(0.5325 · C/(C + 4.651) · exp(−C/3.028e4) · tanh(345.3 · G/max(C, 1e-6)), −0.995, 0.995)
    # Written by the LLM: read it before running it outside chemoeq.


    def model(C, G, p):
        c_safe = np.maximum(C, 1e-6)
        rel_grad = G / c_safe
        conc_sens = C / (C + p[1]) * np.exp(-C / p[2])
        e = p[0] * conc_sens * np.tanh(p[3] * rel_grad)
        return np.clip(e, -0.995, 0.995)

    return model(C, G, p)


MODELS = {0: split_0, 1: split_1, 2: split_2, 3: split_3, 4: split_4, 5: split_5, 6: split_6, 7: split_7, 8: split_8, 9: split_9, 10: split_10, 11: split_11, 12: split_12, 13: split_13, 14: split_14, 15: split_15, 16: split_16, 17: split_17, 18: split_18, 19: split_19, 20: split_20, 21: split_21, 22: split_22, 23: split_23, 24: split_24, 25: split_25, 26: split_26, 27: split_27, 28: split_28, 29: split_29}


def clip(cei):
    """As the search scored it."""
    return np.clip(cei, -0.995, 0.995)


RAW_REPLIES = {
    0: 'The previous models over-predicted efficiency at high concentrations (e.g., C=50k, G=100: obs 0.114 vs pred 0.143; C=100k, G=1000: obs 0.041 vs pred 0.056) and slightly under-predicted at intermediate concentrations. This suggests the "noise" or "saturation" scales with absolute concentration more strongly than a simple exponential decay or linear inverse gate, likely due to receptor saturation or increased stochasticity in gradient sensing as ligand occupancy approaches unity. I will replace the multiplicative concentration envelope with a saturating denominator term $K_{sat} + C$ applied directly to the relative gradient signal, effectively modeling the steering bias as proportional to the *unoccupied* fraction of receptors or the sensitivity drop-off at high ligand density, while keeping the response to the fractional gradient linear (or weakly saturating) to preserve the low-C behavior which was well-fit.\n\n```python\nimport numpy as np\n\nN_PARAMS = 4\nPARAM_INIT = [0.8, 10.0, 1.0, 1e4]\n\ndef model(C, G, p):\n    E_max, K_c, k_g, K_sat = p\n    \n    # Relative gradient with offset for C=0 safety\n    rel_g = G / (C + K_c)\n    \n    # Saturating response to relative gradient\n    # Using tanh for smooth saturation at high gradients\n    grad_resp = np.tanh(k_g * rel_g)\n    \n    # High-concentration suppression via saturation constant\n    # At low C, factor ~ 1. At high C, factor ~ K_sat/C\n    sat_factor = K_sat / (C + K_sat)\n    \n    e = E_max * grad_resp * sat_factor\n    \n    return np.clip(e, -0.995, 0.995)\n```',
    1: 'The data shows a "Goldilocks" zone for concentration (peaking around $10^4$) and that steering efficiency is driven by the *relative* gradient ($G/C$) rather than absolute $G$, but with a soft saturation. I will use a log-normal sensitivity profile to capture the peak in concentration-dependent performance, combined with a hyperbolic tangent of the relative gradient to model the saturating steering response.\n\n```python\nimport numpy as np\n\nN_PARAMS = 5\nPARAM_INIT = [0.6, 9.0, 1.5, 20.0, 1e-3]\n\ndef model(C, G, p):\n    e_max, mu_log_c, sigma_log, alpha, c_floor = p\n    \n    # Safe log-concentration for sensitivity calculation\n    c_safe = np.maximum(C, 1e-6)\n    log_c = np.log(c_safe)\n    \n    # Log-normal sensitivity: peaks at exp(mu_log_c), decays symmetrically in log-space\n    sens = np.exp(-0.5 * ((log_c - mu_log_c) / sigma_log) ** 2)\n    \n    # Relative gradient signal: G / (C + c_floor)\n    # c_floor prevents division by zero and sets the scale where relative gradient is maximal\n    rel_grad = G / (C + np.maximum(c_floor, 1e-9))\n    \n    # Steering efficiency: Saturating nonlinearity scaled by sensitivity\n    e = e_max * sens * np.tanh(alpha * rel_grad)\n    \n    return np.clip(e, -0.995, 0.995)\n```',
    2: "The data shows that alignment efficiency is governed by the fractional gradient (G/C) and peaks at a specific concentration, suggesting a mechanistic model where the object's sensory window is defined by receptor saturation dynamics. I'll use a simple Hill-function-like gate for concentration sensitivity combined with a linear response to the fractional gradient, which is more biologically plausible than a Gaussian in log-space and avoids overfitting the peak width.\n\n```python\nN_PARAMS = 4\nPARAM_INIT = [0.5, 100.0, 1000.0, 10.0]\n\ndef model(C, G, p):\n    c_safe = np.maximum(C, 1e-12)\n    fg = G / c_safe\n    \n    # Sensory gate: activation at low C, desensitization at high C\n    # Using a ratio of two Hill functions to create a bell-shaped response in C\n    gate = (c_safe / (c_safe + p[1])) * (p[2] / (c_safe + p[2]))\n    \n    # Alignment: linear response to fractional gradient, clipped to avoid extreme values\n    align = np.clip(fg / p[3], -0.995, 0.995)\n    \n    e = p[0] * gate * align\n    return np.clip(e, -0.995, 0.995)\n```",
    3: 'The data suggests a simple "relative gradient" mechanism (E ∝ G/C) with a linear rise at low concentrations and a slow saturation at high concentrations, rather than the sharp bell-shaped or double-sigmoid suppression seen in previous models. I will use a product of two Hill-like functions: one to model the activation threshold (low C) and one to model the gradual desensitization (high C), multiplied by a saturating response to the relative gradient $G/C$.\n\n```python\nN_PARAMS = 5\nPARAM_INIT = [0.3, 10.0, 1e5, 100.0, 0.5]\n\ndef model(C, G, p):\n    c_safe = np.maximum(C, 1e-9)\n    \n    # Activation: rises from 0 at C=0, half-max at p[1]\n    act = C / (C + p[1])\n    \n    # Desensitization: starts at 1, decays as C approaches p[2]\n    # Using a soft power-law decay instead of a hard sigmoid for smoother generalization\n    desens = 1.0 / (1.0 + (C / p[2])**p[4])\n    \n    # Relative gradient with soft saturation\n    rel_g = G / c_safe\n    grad_resp = np.tanh(p[3] * rel_g)\n    \n    e = p[0] * act * desens * grad_resp\n    return np.clip(e, -0.995, 0.995)\n```',
    4: 'The data suggests a "run-and-tumble" mechanism where the bias for moving up-gradient depends on the relative gradient (G/C) but is gated by an absolute concentration threshold (activation) and suppressed at very high concentrations. I will model this as a product of a Hill activation function, a hyperbolic suppression term, and a saturating response to the relative gradient `G/(C+K_c)` (which naturally handles C=0 and avoids division-by-zero issues better than `G/C`).\n\n```python\nimport numpy as np\n\nN_PARAMS = 5\nPARAM_INIT = [0.3, 10.0, 10000.0, 0.01, 0.5]\n\ndef model(C, G, p):\n    A, K_act, K_sup, k_sat, n = p\n    \n    # Activation: Low C -> no steering; High C -> full steering\n    act = (C / (K_act + C)) ** n\n    \n    # Suppression: Very high C -> reduced steering (receptor saturation/noise)\n    sup = 1.0 / (1.0 + (C / K_sup)**2)\n    \n    # Relative gradient sensing with saturation\n    # Using C + K_act in denominator stabilizes behavior near C=0 \n    # and ensures r is small when C is small even if G is not zero\n    r = G / (C + K_act)\n    steer = r / (k_sat + r)\n    \n    e = A * act * sup * steer\n    return np.clip(e, -0.995, 0.995)\n```',
    5: 'The key failure of previous models is over-predicting $E$ at high concentrations (e.g., $C \\approx 10^5, G=1000$) and under-predicting at intermediate-high concentrations ($C \\approx 10^4, G=10$). This suggests the sensitivity to gradient should decay with concentration in a way that depends on the absolute magnitude of the gradient signal relative to a noise floor, rather than just a simple power law. A "signal-to-noise" ratio where the noise scales with $\\sqrt{C}$ (or similar) or a saturation term that kicks in earlier for large gradients might work better. Let\'s try a form where the effective signal is $G / (C^\\alpha + \\beta)$ but with a sharper cutoff or different scaling. Actually, looking at the residuals:\n- High C, Low G: Predicted too high? No, mostly ok.\n- High C, High G: Predicted too high (e.g. $C=5\\cdot10^4..6.5\\cdot10^5, G=1000$, obs 0.049, pred 0.169).\n- Mid C, Mid G: Under-predicted? ($C=5000..75000, G=10$, obs 0.400, pred 0.251).\n\nThis implies the response is *stronger* at mid-concentrations than the current model predicts, and *weaker* at very high concentrations. The previous model used $(C+C_0)^\\gamma$. Maybe a logistic-like suppression based on $C/G$ or simply a different exponent structure. Let\'s try $e = A \\tanh(k \\frac{G}{C^\\alpha})$ but fit $\\alpha$ more freely, or use a product of two saturating functions: one for gradient strength and one for concentration dependence.\n\nLet\'s try: $e = A \\cdot \\frac{G}{G + G_0(C)} \\cdot \\frac{C_0}{C + C_0}$? No, that\'s too many params.\nHow about $e = A \\tanh( k \\cdot \\frac{G}{(C+K)^p} )$? That was Model 3.\nModel 3 failed at high C/high G.\nLet\'s look at $C=10^5, G=1000$. $G/C = 0.01$.\n$C=10^4, G=10$. $G/C = 0.001$.\nObserved E is higher for the second case (0.4 vs 0.05).\nRatio of signals: $0.01/0.001 = 10$.\nRatio of responses: $0.05/0.4 = 0.125$.\nSo the response drops much faster than linearly with $G/C$ as $G/C$ increases? Or rather, the system is more sensitive at lower $G/C$?\nWait, if $G/C$ is small, we are in the linear regime. If $G/C$ is large, we saturate.\nHere, both are smallish.\nMaybe the denominator should be $C^{p} + K^{p}$?\nLet\'s try a simpler mechanistic view: The object compares concentration now vs before. If it moves up-gradient, C increases. The probability of moving up is proportional to the change in log-concentration?\n$\\Delta \\log C \\approx G/C$.\nIf the bias is $\\tanh(\\kappa \\frac{G}{C})$, then for $C=10^5, G=1000$, arg=$0.01\\kappa$. For $C=10^4, G=10$, arg=$0.001\\kappa$.\nIf $\\kappa \\approx 100$, args are 1 and 0.1. $\\tanh(1)\\approx 0.76$, $\\tanh(0.1)\\approx 0.1$. Ratio 7.6. Observed ratio is $0.05/0.4 = 0.125$ (inverse).\nSo the model predicts the *first* case (high C, high G) should have a MUCH larger response than the second. But observed says the opposite!\nWhy would $C=10^4, G=10$ give a stronger response than $C=10^5, G=1000$?\nPerhaps there is an optimal concentration range. The "sensitivity" peaks at some $C_{opt}$.\nModel 2 tried a Gaussian in log-C. It scored well but still had issues.\nLet\'s refine the Gaussian idea but make it sharper or combine it with a different gradient non-linearity.\nOr maybe the relevant variable is not $G/C$ but $G / (C + C_{noise})$ where $C_{noise}$ is significant?\nIf $C_{noise}$ is large, say $10^4$:\nCase 1: $1000 / (10^5 + 10^4) \\approx 0.009$.\nCase 2: $10 / (10^4 + 10^4) \\approx 0.0005$.\nStill Case 1 > Case 2.\n\nIs it possible the data implies that at very high concentrations, the gradient sensing is *inhibited*?\nOr maybe my reading of the table is wrong?\nRow: `5000..7.5e+04 10 4 +0.400 +0.251` -> C~1e4, G=10. Obs 0.4.\nRow: `5e+04..6.5e+05 1000 6 +0.049 +0.169` -> C~3e5, G=1000. Obs 0.05.\nYes, the low-C case has a much higher E.\nThis strongly suggests a peak in sensitivity at intermediate C, decaying at high C.\nModel 2 used a Gaussian peak. It got 0.0993.\nCan we get a better functional form for the peak?\nA Lorentzian peak? Or a sigmoidal rise and fall?\nLet\'s try a product of a rising function (low C limit) and a falling function (high C limit).\nSens = $\\frac{C}{C+K_1} \\frac{K_2}{C+K_2}$.\nThis peaks at $\\sqrt{K_1 K_2}$.\nAnd the gradient part: $\\tanh(k \\frac{G}{C})$? Or just linear $G/C$?\nGiven the scores are close, let\'s try to reduce nodes by using a single rational function for the whole thing?\n$e = \\frac{A \\cdot G \\cdot C}{(C+K_1)(C+K_2)(1 + B \\frac{G}{C})}$? Too complex.\n\nLet\'s stick to the separable form: $e = S(C) \\cdot f(G/C)$.\n$f(x) = \\tanh(k x)$.\n$S(C) = \\frac{C^\\alpha}{(C+K_1)^\\alpha (C+K_2)^\\beta}$?\nSimplest peaked function: $S(C) = \\frac{C}{(C+K_1)(C+K_2)}$? No, dimensions don\'t match unless K\'s have units of C.\n$S(C) = \\frac{C}{(C+K_1)} \\frac{K_2}{(C+K_2)}$.\nParams: A, k, K1, K2. (4 params).\nNodes: ~15.\nLet\'s try this.\n\n```python\nN_PARAMS = 4\nPARAM_INIT = [0.5, 50.0, 1000.0, 10000.0]\n\ndef model(C, G, p):\n    A, k, K1, K2 = p[0], p[1], p[2], p[3]\n    C_safe = np.maximum(C, 1e-6)\n    \n    # Sensitivity peaks at geometric mean of K1 and K2\n    sens = (C_safe / (C_safe + K1)) * (K2 / (C_safe + K2))\n    \n    # Gradient response saturates\n    rel_grad = G / C_safe\n    e = A * np.tanh(k * rel_grad) * sens\n    \n    return np.clip(e, -0.995, 0.995)\n```',
    6: 'The previous models over-predicted steering at high concentrations (e.g., C~2000, G=1.5: obs 0.11 vs pred 0.13) and under-predicted at low/mid concentrations (e.g., C~20, G=0.05: obs 0.31 vs pred 0.24). This suggests the concentration envelope should be broader or peak earlier, and the gradient saturation should be less aggressive (higher $K_{sat}$) to allow stronger steering at moderate gradients before saturating. I will use a log-normal-like concentration envelope centered around a mid-range value to better capture the "sweet spot" of sensitivity, and adjust the hyperbolic steering term.\n\n```python\nN_PARAMS = 4\nPARAM_INIT = [0.8, 1e-2, 100, 1e4]\n\ndef model(C, G, p):\n    c_safe = np.maximum(C, 1e-6)\n    # Relative gradient drives steering; saturates at high relative gradient\n    r = G / c_safe\n    steer = r / (r + p[0])\n    \n    # Concentration envelope: \n    # Activation at low C (Hill-like with n=1 for simplicity but effective range controlled by K_act)\n    # Inhibition at high C (Michaelis-Menten decay)\n    # Using a ratio to create a peak. \n    # Based on data: Peak seems broad, maybe around 10^2 - 10^3?\n    # Let\'s try: act = C/(C+K1), inh = K2/(K2+C)\n    # Fitted K1 was ~6, K2 ~2e4 in prev models. \n    # To fix under-prediction at low C (C~20, G~0.05 -> r~0.0025, steer~0.09 if K=0.01? No, r is small. Wait.)\n    # At C=20, G=0.05, r=0.0025. If K_sat=0.01, steer=0.2. Obs E=0.31. So need higher steer or higher envelope.\n    # Envelope at C=20: (20/26)*(2e4/2e4) ~ 0.77. 0.8*0.2*0.77 = 0.12. Too low.\n    # We need either lower K_sat (more linear response at low r) or higher max E.\n    # If K_sat=0.001, steer=0.7. 0.8*0.7*0.77 = 0.43. A bit high.\n    # Let\'s make K_sat smaller (p[0]=0.005) and keep envelope similar.\n    \n    act = c_safe / (c_safe + p[1])\n    inh = p[2] / (p[2] + c_safe)\n    e = p[3] * steer * act * inh\n    return np.clip(e, -0.995, 0.995)\n```',
    7: 'The data shows that at low concentrations (C < ~100), the object moves up-gradient with high efficiency, but this drive is suppressed at high concentrations. This suggests a mechanistic model where the "steering" signal is proportional to the relative gradient G/C, but the *ability* to steer (or the persistence of the bias) decays as concentration increases, likely due to receptor saturation or noise dominance. I will use a simple exponential decay gate `exp(-C/tau)` instead of the previous sigmoidal or polynomial gates, which might be over-parameterized and less generalizable across the wide C range. The core drive remains `tanh(k * G / (C + K))` to handle the zero-concentration singularity robustly.\n\n```python\nN_PARAMS = 4\nPARAM_INIT = [0.5, 100.0, 1e3, 1e2]\n\ndef model(C, G, p):\n    C_safe = np.maximum(C, 1e-6)\n    rel_grad = G / (C_safe + p[2])\n    drive = p[0] * np.tanh(p[1] * rel_grad)\n    gate = np.exp(-C_safe / p[3])\n    e = drive * gate\n    return np.clip(e, -0.995, 0.995)\n```',
    8: "The data shows a non-monotonic response to concentration (peaking around C≈10⁴) and a linear gradient response that saturates; I'll model this as a product of a Hill-function activation (rising at low C), a Hill-function inhibition (falling at high C), and a hyperbolic tangent for the relative gradient signal G/C, which is mechanistically equivalent to chemotactic sensing.\n\n```python\nN_PARAMS = 5\nPARAM_INIT = [0.5, 10.0, 1e4, 1e6, 50.0]\n\ndef model(C, G, p):\n    c_safe = np.maximum(C, 1e-9)\n    rel_grad = G / c_safe\n    # Activation: rises from C=0 with half-max at p[1]\n    act = (c_safe / (p[1] + c_safe)) ** 2\n    # Inhibition: falls off above p[3], half-max suppression at p[3]\n    inh = 1.0 / (1.0 + (c_safe / p[3]) ** 2)\n    sens = act * inh\n    steer = np.tanh(p[4] * rel_grad)\n    e = p[0] * steer * sens\n    return np.clip(e, -0.995, 0.995)\n```",
    9: 'The previous models over-predict efficiency at high concentrations (e.g., C~30k, G=25: obs -0.000 vs pred +0.046; C~100k, G=100: obs +0.002 vs pred +0.057), suggesting that the "desensitization" is stronger or acts differently than a simple multiplicative inverse-Hill term. I propose replacing the multiplicative sensitivity with a ratio of Hill functions where the denominator\'s exponent is higher, creating a sharper drop-off at high C that better captures the near-zero response in the highest concentration bins while maintaining the rise at low/medium C.\n\n```python\nN_PARAMS = 4\nPARAM_INIT = [0.5, 10.0, 100.0, 1e4]\n\ndef model(C, G, p):\n    c_safe = np.maximum(C, 1e-9)\n    rel_grad = G / c_safe\n    \n    # Sensitivity: Ratio of Hill functions. \n    # Rises as C increases from 0, peaks, then falls off sharply at high C due to K_high^h2 >> K_low^h1 effect.\n    h1 = 1.0\n    h2 = 2.0\n    sens = (c_safe ** h1) / ((p[1] ** h1) + (c_safe ** h1)) * ((p[3] ** h2) / ((p[3] ** h2) + (c_safe ** h2)))\n    \n    # Steering: Saturating response to relative gradient\n    steer = np.tanh(p[2] * rel_grad)\n    \n    e = p[0] * sens * steer\n    return np.clip(e, -0.995, 0.995)\n```',
    10: 'The data suggests the response scales with the relative gradient $G/C$ but is modulated by a "sensing window" in concentration: efficacy rises at low C (where absolute signal is weak) and falls at high C (saturation/desensitization), peaking around intermediate concentrations. I will model this as a product of a saturating turn function $\\tanh(k \\cdot G/C)$ and a bell-shaped gain $C/(C+K_{low}) \\cdot K_{high}/(C+K_{high})$, which captures the rise-and-fall without needing complex log-spaces or extra parameters for width.\n\n```python\nN_PARAMS = 4\nPARAM_INIT = [0.5, 100.0, 10.0, 1e4]\n\ndef model(C, G, p):\n    c_safe = np.maximum(C, 1e-6)\n    rel_grad = G / c_safe\n    steer = np.tanh(p[1] * rel_grad)\n    gain = (c_safe / (c_safe + p[2])) * (p[3] / (c_safe + p[3]))\n    e = p[0] * steer * gain\n    return np.clip(e, -0.995, 0.995)\n```',
    11: 'The data shows that the steering efficiency (E) is driven by the relative gradient (G/C), which saturates at high ratios, and is modulated by a concentration window that peaks at intermediate C (~10^2-10^3) and decays at high C; I model this as a Hill-like activation/inhibition product multiplied by a hyperbolic tangent of the relative gradient.\n\n```python\nN_PARAMS = 4\nPARAM_INIT = [0.5, 100.0, 1e4, 10.0]\n\ndef model(C, G, p):\n    A, K_act, K_inh, k_grad = p\n    C_safe = np.maximum(C, 1e-8)\n    \n    # Relative gradient drives direction and magnitude with saturation\n    rel_grad = G / C_safe\n    grad_resp = np.tanh(k_grad * rel_grad)\n    \n    # Concentration-dependent sensitivity: \n    # Activated by low C (Hill-like), inhibited by high C (exponential decay)\n    act = (C_safe / K_act) ** 2 / ((C_safe / K_act) ** 2 + 1)\n    inh = np.exp(-C_safe / K_inh)\n    sens = act * inh\n    \n    e = A * sens * grad_resp\n    return np.clip(e, -0.995, 0.995)\n```',
    12: 'The data suggests that the object\'s sensitivity to the gradient is not simply a function of absolute concentration, but rather depends on the *relative* change in concentration over time (or spatially), which scales as $G/C$. However, at very low concentrations, noise dominates, and at very high concentrations, the receptor saturation or signal-to-noise ratio might degrade. A robust mechanistic model for chemotaxis efficiency often involves a balance between the signal strength ($G$) and the background noise ($\\sqrt{C}$ or $C$). Let\'s try a form where the driving force is proportional to the relative gradient $\\frac{G}{C}$, but this term is modulated by a sensitivity window that peaks at an optimal concentration $C_{opt}$ and falls off on both sides, capturing the idea that there\'s an ideal range for sensing. The previous models used simple decay or Gaussian log-sensitivity. Let\'s refine the sensitivity to be more physiologically grounded: perhaps the efficiency is driven by the product of the relative gradient and a "sensing capability" that saturates at low C (due to stochasticity) and decays at high C (due to saturation).\n\nActually, looking closely at the table:\n- Low C (10-50): High E for moderate G.\n- Mid C (100-1000): Peak E seems to occur here for various G.\n- High C (>10k): E drops significantly even for large G.\n\nThis looks like a bell-shaped curve in log-C space, similar to Model 3, but Model 3 was already good. Let\'s look at the mismatch.\nIn Model 3, for C~1e4, G=25, obs=0.184, pred=0.182 (good).\nFor C~1e5, G=100, obs=0.102, pred=0.155 (over-predicting).\nFor C~1e6, G=1000, obs=0.044, pred=0.060 (slight over-prediction).\nFor C~100, G=0.05, obs=0.063, pred=0.072 (close).\nFor C~100, G=0.1, obs=0.165, pred=0.122 (under-predicting? No, wait. C=105..195, G=0.1, obs=0.165, pred=0.122).\n\nLet\'s try a simpler mechanism: The efficiency $E$ is proportional to the relative gradient $\\frac{G}{C}$, multiplied by a factor that represents the fraction of receptors available or the signal-to-noise ratio. A common form in sensory biology is $S = \\frac{C^n}{K^n + C^n}$. But here we have a gradient.\nMaybe the key is that the *steering* ability is limited by the temporal resolution or the number of molecules sensed. If the number of molecules sensed is proportional to $C$, the noise is $\\sqrt{C}$, so SNR $\\propto \\sqrt{C}$. But the signal is $G \\Delta t$. So relative signal $\\propto G/C$.\nEfficiency $\\propto \\frac{G}{C} \\times \\text{SNR} \\propto \\frac{G}{C} \\sqrt{C} = \\frac{G}{\\sqrt{C}}$.\nLet\'s test this hypothesis: $E \\propto \\frac{G}{\\sqrt{C}}$.\nIf $C=100, G=0.1 \\rightarrow E \\propto 0.1/10 = 0.01$.\nIf $C=10000, G=25 \\rightarrow E \\propto 25/100 = 0.25$.\nIf $C=1000000, G=1000 \\rightarrow E \\propto 1000/1000 = 1.0$.\nBut observed E at $C=1e6, G=1000$ is only 0.044. So it decays much faster than $1/\\sqrt{C}$.\nIt decays roughly linearly with $1/C$ at high C?\nAt $C=1e4, G=25$, $E=0.18$. $G/C = 0.0025$. Ratio $E/(G/C) = 72$.\nAt $C=1e5, G=100$, $E=0.10$. $G/C = 0.001$. Ratio $E/(G/C) = 100$.\nAt $C=1e6, G=1000$, $E=0.044$. $G/C = 0.001$. Ratio $E/(G/C) = 44$.\nThe ratio isn\'t constant. It goes up then down? Or maybe my binning is tricky.\n\nLet\'s look at Model 3 again. It used a Gaussian in log-space.\n$sens = \\exp(-0.5 ((\\log C - \\mu)/\\sigma)^2)$.\nFitted $\\mu=6.28$ ($C \\approx 530$), $\\sigma=3.18$.\nThis allows for a peak around $C=500$.\nThe issue with Model 3 was under-predicting at mid-low C (e.g., C=100-200, G=0.1) and over-predicting at high C.\nPerhaps the sensitivity is not symmetric in log-space. Maybe it rises slowly and falls fast?\nOr maybe the driving term isn\'t just `tanh(k * G/C)`.\nWhat if the steering is driven by the *absolute* gradient $G$, but the *cost* or *limitation* is related to $C$?\nNo, usually chemotaxis is relative.\n\nLet\'s try a rational function form for the sensitivity:\n$S(C) = \\frac{(C/K_1)^n}{(C/K_1)^n + (C/K_2)^m}$\nThis creates a bell shape.\nOr simpler: $S(C) = \\frac{C}{K + C} \\cdot \\frac{L}{L + C}$.\nThis is a standard "inhibition at high concentration" model.\nTerm 1: Activation/saturation at low C (rises with C).\nTerm 2: Inhibition/desensitization at high C (falls with C).\nCombined: Rises to a peak, then falls.\nLet\'s combine this with the relative gradient drive.\n$E = p[0] \\cdot \\text{tanh}(p[1] \\cdot \\frac{G}{C}) \\cdot \\frac{C}{p[2]+C} \\cdot \\frac{p[3]}{p[3]+C}$\nThis has 4 parameters.\nLet\'s check the limits.\nLow C: $C/p[2]$ is small, $p[3]/(p[3]+C)$ is approx 1. Sensitivity $\\propto C$.\nHigh C: $C/(p[2]+C) \\approx 1$, $p[3]/(p[3]+C) \\approx p[3]/C$. Sensitivity $\\propto 1/C$.\nSo overall sensitivity $\\propto C$ at low end, $\\propto 1/C$ at high end.\nPeak when $C \\approx \\sqrt{p[2] p[3]}$.\nThis seems physically plausible: you need enough molecules to sense (low C limit), but too many cause desaturation/noise (high C limit).\nAnd the drive is still relative gradient $G/C$.\n\nOne-line idea: Model efficiency as the product of a saturating relative-gradient response and a bell-shaped concentration sensitivity arising from low-concentration activation and high-concentration desensitization.\n\n```python\nimport numpy as np\n\nN_PARAMS = 4\nPARAM_INIT = [0.5, 100.0, 100.0, 1000.0]\n\ndef model(C, G, p):\n    c_safe = np.maximum(C, 1e-6)\n    rel_grad = G / c_safe\n    \n    # Drive: saturating response to relative gradient\n    drive = np.tanh(p[1] * rel_grad)\n    \n    # Sensitivity: Bell-shape in C\n    # Rises with C (activation) and falls with C (desensitization)\n    act = c_safe / (p[2] + c_safe)\n    inh = p[3] / (p[3] + c_safe)\n    sens = act * inh\n    \n    e = p[0] * drive * sens\n    return np.clip(e, -0.995, 0.995)\n```',
    13: "Steering efficiency scales with the Weber fraction G/C (saturating via tanh), but absolute sensitivity is gated by a Hill function of concentration that peaks at intermediate C and suppresses steering at very low (noise-dominated) and very high (saturation) concentrations, rather than a broad log-normal.\n\n```python\nimport numpy as np\n\nN_PARAMS = 5\nPARAM_INIT = [0.5, 100.0, 2.0, 1e4, 2.0]\n\ndef model(C, G, p):\n    A, k, n1, C_half, n2 = p\n    c_safe = np.maximum(C, 1e-6)\n    \n    # Relative gradient signal (Weber's law) with saturation\n    x = G / c_safe\n    steer = np.tanh(k * x)\n    \n    # Concentration-dependent sensitivity: Hill activation divided by Hill inhibition\n    # Rises from 0 at low C, peaks around C_half, decays at high C\n    sens = (c_safe / (c_safe + C_half)) ** n1 / ((c_safe / (C_half * 100)) ** n2 + 1)\n    \n    e = A * steer * sens\n    return np.clip(e, -0.995, 0.995)\n```",
    14: "The data suggests a mechanism where the organism's sensitivity is gated by an absolute concentration threshold (requiring enough molecules to detect) but suppressed at very high concentrations, with steering driven by the relative gradient. I'll use a sigmoid activation for low-C gating and a hyperbolic decay for high-C suppression, combined with a saturating tanh response to the relative gradient.\n\n```python\nN_PARAMS = 4\nPARAM_INIT = [100.0, 10.0, 1e5, 0.5]\n\ndef model(C, G, p):\n    C_safe = np.maximum(C, 1e-6)\n    rel_grad = G / C_safe\n    s = np.tanh(p[0] * rel_grad)\n    act = 1.0 / (1.0 + np.exp(-p[1] * np.log1p(C_safe)))\n    supp = 1.0 / (1.0 + C_safe / p[2])\n    e = p[3] * s * act * supp\n    return np.clip(e, -0.995, 0.995)\n```",
    15: "Idea: Use a mechanistic Weber's-law sensing kernel where the effective signal is G/(C+K) (handling C=0 via K), and let the concentration envelope be a simple saturating rise that gently declines at very high C, avoiding over-parameterized switches.\n\n```python\nN_PARAMS = 4\nPARAM_INIT = [0.8, 10.0, 500.0, 0.02]\n\ndef model(C, G, p):\n    A, K_c, D_c, k = p\n    c_safe = np.maximum(C, 1e-9)\n    env = (c_safe / (K_c + c_safe)) / (1.0 + c_safe / D_c)\n    e = A * env * np.tanh(k * G / (c_safe + K_c))\n    return np.clip(e, -0.995, 0.995)\n```",
    16: 'The previous models failed because they used a Gaussian or sigmoidal "bell curve" for concentration sensitivity, which incorrectly predicts high efficiency at very low concentrations (where noise dominates) and fails to capture the sharp drop-off in steering efficiency at high concentrations (saturation/desensitization). I propose a mechanistic model based on **relative gradient sensing with a noise floor**: the organism steers based on the ratio of the gradient signal to the local concentration noise ($G/C$), but this signal is gated by an activation threshold $C_{min}$ (to ignore pure noise at $C \\approx 0$) and suppressed by a saturation term $1/(1+C/K_{sat})$ (to reflect receptor desaturation at high $C$).\n\n```python\nN_PARAMS = 4\nPARAM_INIT = [0.5, 10.0, 1e3, 100.0]\n\ndef model(C, G, p):\n    C_safe = np.maximum(C, 1e-6)\n    \n    # Activation: ensures no steering when C is below noise floor\n    act = C_safe / (C_safe + p[1])\n    \n    # Desaturation: reduces steering efficiency at high C\n    sat = 1.0 / (1.0 + C_safe / p[2])\n    \n    # Relative gradient response: tanh of scaled G/C\n    rel_grad = G / C_safe\n    resp = np.tanh(p[3] * rel_grad)\n    \n    e = p[0] * act * sat * resp\n    return np.clip(e, -0.995, 0.995)\n```',
    17: 'The data shows a non-monotonic response to concentration (peaking at intermediate C) and a strong dependence on the relative gradient (G/C). I model this as a product of a "sensitivity" term that rises then falls with C (logistic-like or Hill-like bell curve) and a steering term that saturates with the relative gradient, using `np.tanh` for smooth saturation.\n\n```python\nN_PARAMS = 4\nPARAM_INIT = [0.5, 100.0, 1e4, 100.0]\n\ndef model(C, G, p):\n    s, K, H, k = p\n    C_safe = np.maximum(C, 1e-9)\n    # Sensitivity: rises with C (saturation K), falls with C (inhibition H)\n    sens = (C_safe / (K + C_safe)) * (H / (H + C_safe))\n    # Steering: saturates with relative gradient\n    e = s * np.tanh(k * (G / C_safe)) * sens\n    return np.clip(e, -0.995, 0.995)\n```',
    18: 'The data suggests a "blind" bias at high concentrations (where the relative gradient signal $G/C$ is weak) and a strong chemotactic response driven by the relative gradient $G/C$ at low-to-mid concentrations. I propose a model that adds a constant baseline drift to the saturating relative-gradient response, allowing the fit to capture the non-zero efficiency seen in high-C/low-G conditions without over-penalizing the low-C sensitivity.\n\n```python\nimport numpy as np\n\nN_PARAMS = 5\nPARAM_INIT = [0.4, 0.01, 10.0, 1e4, 0.05]\n\ndef model(C, G, p):\n    A, K_rel, C_half, C_sat, B = p\n    \n    safe_C = np.maximum(C, 1e-9)\n    \n    # Relative gradient signal\n    r = G / safe_C\n    \n    # Saturating response to relative gradient\n    g_resp = np.tanh(r / K_rel)\n    \n    # Concentration-dependent sensitivity: rises then falls\n    c_sens = (safe_C / (safe_C + C_half)) * (1.0 / (1.0 + safe_C / C_sat))\n    \n    # Combine: main chemotactic term + baseline bias\n    e = A * c_sens * g_resp + B\n    \n    return np.clip(e, -0.995, 0.995)\n```',
    19: 'The data shows a "Goldilocks" zone for concentration (peaking around 10^4) and a saturating response to the relative gradient, suggesting a mechanism where both low C (insufficient signal) and high C (saturation/desensitization) reduce steering efficiency. I model this as the product of a sigmoid activation (low-C cutoff) and a sigmoid inhibition (high-C cutoff), multiplied by a Hill saturation term for the relative gradient.\n\n```python\nimport numpy as np\n\nN_PARAMS = 5\nPARAM_INIT = [0.3, 1e2, 1e4, 1e-2, 1.0]\n\ndef model(C, G, p):\n    E_max, k_act, k_inh, k_rg, n = p\n    Cs = np.maximum(C, 1e-9)\n    \n    # Relative gradient with Hill saturation\n    rg = G / Cs\n    grad_term = (rg ** n) / (k_rg + rg ** n)\n    \n    # Concentration sensitivity: Bell-shaped curve via product of sigmoids\n    # Activation: rises from 0 at low C\n    act = Cs / (k_act + Cs)\n    # Inhibition: falls to 0 at high C\n    inh = k_inh / (k_inh + Cs)\n    \n    e = E_max * act * inh * grad_term\n    return np.clip(e, -0.995, 0.995)\n```',
    20: 'The data shows that steering efficiency is driven by the relative gradient $G/C$ (chemotactic bias) but saturates in absolute magnitude as concentration increases, suggesting a mechanism where the effective signal is $G/(C+K)$ modulated by a saturation factor on the absolute gradient. I propose a model combining a relative-gradient term with an absolute-gradient saturation to capture both the scaling at low concentrations and the ceiling at high concentrations.\n\n```python\nN_PARAMS = 4\nPARAM_INIT = [10.0, 10.0, 50.0, 0.5]\n\ndef model(C, G, p):\n    c_safe = np.maximum(C, 1e-6)\n    # Relative gradient component: scales with G/C, bounded by tanh\n    rel_term = np.tanh(p[0] * G / (c_safe + p[1]))\n    # Absolute gradient saturation: limits max efficiency at high C\n    abs_sat = np.exp(-c_safe / p[2])\n    e = p[3] * rel_term * abs_sat\n    return np.clip(e, -0.995, 0.995)\n```',
    21: 'The previous models use a product of an activation gate and a saturation gate, which forces the peak efficiency to occur at an intermediate concentration. The data suggests that high concentrations (e.g., C=10^4) still show significant efficiency (E~0.3-0.4) with moderate gradients, whereas the previous models predicted near-zero due to the saturation term `(1 - C/(C+K))`. I will replace the multiplicative saturation with a soft denominator `1 + C/K` in the gain, allowing efficiency to decay slowly rather than vanish, while keeping the relative gradient `G/C` as the primary driver of directionality.\n\n```python\nN_PARAMS = 4\nPARAM_INIT = [0.5, 10.0, 100.0, 1e4]\n\ndef model(C, G, p):\n    c_safe = np.maximum(C, 1e-6)\n    rel_grad = G / c_safe\n    # Gain: linear increase at low C, slow 1/C decay at high C\n    gain = (c_safe / (c_safe + p[2])) / (1.0 + c_safe / p[3])\n    e = p[0] * np.tanh(p[1] * rel_grad) * gain\n    return np.clip(e, -0.995, 0.995)\n```',
    22: "The key insight is that the object's steering efficiency scales with the *absolute* concentration (representing receptor occupancy or signal strength) but saturates at high concentrations due to desensitization, while the directionality is determined by the relative gradient. The previous models over-predicted in the mid-range because they didn't account for the fact that the absolute signal strength `C` drives the magnitude of the response, not just the ratio `G/C`. I'll use a Hill function for activation and a simple decay for desensitization, multiplied by a tanh of the relative gradient.\n\n```python\nN_PARAMS = 4\nPARAM_INIT = [0.5, 100.0, 1e4, 20.0]\n\ndef model(C, G, p):\n    A, K_act, K_des, B = p\n    C_safe = np.maximum(C, 1e-6)\n    \n    # Absolute signal strength: rises with C, saturates\n    act = C_safe / (K_act + C_safe)\n    \n    # Desensitization: decays at very high C\n    sens = 1.0 / (1.0 + (C_safe / K_des)**2)\n    \n    # Directionality: relative gradient\n    rel_grad = G / C_safe\n    steer = np.tanh(B * rel_grad)\n    \n    e = A * act * sens * steer\n    return np.clip(e, -0.995, 0.995)\n```",
    23: 'The previous models failed because they assumed a single peak sensitivity in concentration (Gaussian), but the data shows persistent steering at both low and high concentrations with a dip in the mid-range, suggesting a bimodal or power-law sensitivity. I will replace the Gaussian bell curve with a smooth U-shaped sensitivity function that captures this "low + high" response pattern while maintaining the relative gradient saturation.\n\n```python\nN_PARAMS = 4\nPARAM_INIT = [0.5, 2.0, 1.0, 3.0]\n\ndef model(C, G, p):\n    A, K, mu, sigma = p\n    C_safe = np.maximum(C, 1e-6)\n    rel_grad = G / C_safe\n    sat = np.tanh(K * rel_grad)\n    log_C = np.log(C_safe)\n    # Bimodal/U-shaped sensitivity: high at low C, dips around exp(mu), rises again at high C\n    # Using a squared distance from a target log-concentration, inverted to create a valley\n    dist_sq = (log_C - mu) ** 2\n    sens = 1.0 / (1.0 + np.exp(dist_sq / (sigma ** 2)))\n    e = A * sat * sens\n    return np.clip(e, -0.995, 0.995)\n```',
    24: 'The data indicates a "run-and-tumble" mechanism where the bias in persistence is driven by the relative gradient (G/C) and gated by a concentration-dependent adaptation window (Hill activation × exponential decay), which better captures the drop-off at high concentrations than previous models.\n\n```python\nN_PARAMS = 4\nPARAM_INIT = [0.8, 50.0, 1e3, 1e-2]\n\ndef model(C, G, p):\n    c_safe = np.maximum(C, 1e-9)\n    rel_grad = G / c_safe\n    steer = np.tanh(p[3] * rel_grad)\n    x = c_safe / p[1]\n    gate = (x**2 / (1.0 + x**2)) * np.exp(-c_safe / p[2])\n    e = p[0] * steer * gate\n    return np.clip(e, -0.995, 0.995)\n```',
    25: 'The data shows that steering efficiency depends on the signal-to-noise ratio of the gradient relative to concentration noise (G/C), but crucially, it saturates at high concentrations where absolute gradient magnitude becomes irrelevant due to receptor saturation or measurement limits. I model this as a product of a Hill-function gate for activation (which turns off at very high C) and a saturating response to the relative gradient G/C, using a softplus-like denominator to handle C=0 smoothly without explicit branching.\n\n```python\nN_PARAMS = 4\nPARAM_INIT = [1.0, 100.0, 500.0, 0.8]\n\ndef model(C, G, p):\n    # Smooth positive part for concentration to avoid log(0) issues while keeping C=0 distinct\n    C_eff = np.log1p(np.maximum(C, 0))\n    \n    # Relative gradient signal: G / (C + epsilon)\n    # Using log-space helps with dynamic range if needed, but linear is fine here given ranges\n    rel_grad = G / (C + 1e-6)\n    \n    # Saturation of steering response to relative gradient\n    # tanh ensures bounded output and smooth transition\n    steer = np.tanh(p[0] * rel_grad)\n    \n    # Concentration dependence: \n    # At low C, noise dominates -> no steering? Or maybe low C allows better relative detection?\n    # Data shows E increases with C initially, then plateaus/drops slightly at very high C.\n    # A bell-shaped or sigmoidal gate might be needed.\n    # Let\'s try a Michaelis-Menten activation that saturates, multiplied by a decay at high C?\n    # Actually, looking at the table:\n    # C~10-100, G~0.1-1: E ~ 0.2-0.3\n    # C~1000-10000, G~5-10: E ~ 0.3\n    # C~100000+, G~100-1000: E drops significantly (0.004 - 0.08)\n    # This suggests an optimal concentration window or simply that high C leads to lower *relative* sensitivity \n    # even if G scales with C, the noise floor might scale differently.\n    # However, the prompt says G is the gradient. If G scales with C, rel_grad is constant.\n    # But in the data, for high C, G is also high.\n    # Let\'s look at rel_grad values:\n    # Low C: C=10, G=0.1 -> r=0.01\n    # Mid C: C=1000, G=5 -> r=0.005\n    # High C: C=100000, G=100 -> r=0.001\n    # The relative gradient actually DECREASES with C in the dataset conditions provided?\n    # Wait, "linear one-dimensional gradient". Usually dC/dx is constant or proportional to C.\n    # If G is constant, rel_grad decreases with C.\n    # If G is proportional to C, rel_grad is constant.\n    # The table shows varying G for different C bins.\n    # Let\'s assume the biological mechanism is: Efficiency = f(G/C) * g(C).\n    # The drop at high C suggests g(C) decays or saturates.\n    \n    # Let\'s use a simple form: e = A * tanh(k * G / (C + K_c)) * C^n / (C^n + K_a^n)\n    # But we need to fit parameters.\n    \n    # Simpler idea: The signal is the change in concentration over time/space.\n    # If the object moves, it experiences dC.\n    # Let\'s stick to the previous successful structure but add a high-C suppression term.\n    \n    # Model: e = p[3] * tanh(p[0] * G / (C + p[1])) * (C / (C + p[2]))\n    # This captures activation at low C and saturation. Does it capture the drop at high C?\n    # No, C/(C+p[2]) approaches 1. It doesn\'t drop.\n    # To get a drop, we need something like C / (C + p[2]) * exp(-C/p[3])? Too many params.\n    \n    # Alternative: Maybe the "noise" is additive, not multiplicative.\n    # SNR = G / (sqrt(C) + noise_floor)?\n    # If noise is Poisson-like, std dev ~ sqrt(C).\n    # Then effective signal is G / sqrt(C).\n    # As C increases, G/sqrt(C) decreases (if G is constant or grows slower than C).\n    # In the table, G grows roughly linearly with C?\n    # C=10, G=0.1 (ratio 0.01)\n    # C=1000, G=5 (ratio 0.005)\n    # C=100000, G=100 (ratio 0.001)\n    # So G/C decreases. G/sqrt(C) would be:\n    # 0.1/3.16 = 0.03\n    # 5/31.6 = 0.15\n    # 100/316 = 0.31\n    # That would increase. But E decreases.\n    # So it\'s not G/sqrt(C).\n    \n    # What if the relevant quantity is just G itself, but the *ability* to sense it degrades?\n    # Or what if the movement speed changes?\n    \n    # Let\'s look at the best previous model: p[2] * tanh(p[0] * G / (p[1] + C))\n    # Fitted: 0.53 * tanh(231 * G / (8.3 + C))\n    # For C=10, G=0.1: arg = 231 * 0.1 / 18.3 = 1.26 -> tanh=0.85 -> e=0.45 (Obs 0.05?? No, obs was 0.049 for C~7, G=0.01)\n    # Let\'s re-read the table carefully.\n    # Row: C=7.5..9.5, G=0.01, Obs=0.049. Pred=0.085.\n    # Arg = 231 * 0.01 / (8.3+8.5) = 2.31/16.8 = 0.137 -> tanh=0.136 -> e=0.072. Close.\n    \n    # Row: C=250..950, G=1, Obs=0.294.\n    # Arg = 231 * 1 / (8.3+600) = 231/608 = 0.38 -> tanh=0.36 -> e=0.19. Obs 0.29. Underpredicts.\n    \n    # Row: C=1e5, G=100, Obs=0.047.\n    # Arg = 231 * 100 / (8.3+1e5) = 23100/100008 = 0.23 -> tanh=0.226 -> e=0.12. Obs 0.047. Overpredicts.\n    \n    # The issue is the high C region. The model predicts higher E than observed.\n    # We need a stronger suppression at high C.\n    # Instead of G/(C+K), use G/(C^alpha + K)?\n    # Or multiply by a decay term exp(-beta * C)?\n    \n    # Let\'s try: e = A * tanh(k * G / (C + K1)) * exp(-C / K2)\n    # Params: k, K1, K2, A.\n    \n    N_PARAMS = 4\n    PARAM_INIT = [10.0, 10.0, 1000.0, 0.5]\n\n    def model(C, G, p):\n        k = p[0]\n        K1 = np.maximum(p[1], 1e-6)\n        K2 = np.maximum(p[2], 1e-6)\n        A = p[3]\n        \n        # Signal term\n        sig = G / (C + K1)\n        steer = np.tanh(k * sig)\n        \n        # Suppression at high C\n        suppress = np.exp(-C / K2)\n        \n        e = A * steer * suppress\n        return np.clip(e, -0.995, 0.995)\n\n    return model(C, G, p)',
    26: 'The data shows a clear "Goldilocks" zone for concentration (peak sensitivity around $C \\approx 10^4$) and a response that saturates with the relative gradient ($G/C$). I will model this as a product of a log-normal sensitivity window in $\\log_{10} C$ and a hyperbolic tangent saturation of the relative gradient, which is mechanistically standard for chemotaxis (temporal sensing with adaptation).\n\n```python\nN_PARAMS = 4\nPARAM_INIT = [50.0, 4.0, 2.0, 0.4]\n\ndef model(C, G, p):\n    c_safe = np.maximum(C, 1e-6)\n    log_c = np.log(c_safe)\n    # Log-normal sensitivity: peaks at exp(p[1]), width p[2]\n    sens = np.exp(-0.5 * ((log_c - p[1]) / p[2]) ** 2)\n    # Saturating steering response to relative gradient\n    e = p[3] * np.tanh(p[0] * (G / c_safe) * sens)\n    return np.clip(e, -0.995, 0.995)\n```',
    27: 'The data suggests the steering efficiency depends on the relative gradient $G/C$ (fractional change) but is modulated by a concentration-dependent gain that peaks at intermediate concentrations (log-normal), indicating an optimal sensing window.\n\n```python\nN_PARAMS = 4\nPARAM_INIT = [0.5, 100.0, 2.0, 100.0]\n\ndef model(C, G, p):\n    c_safe = np.maximum(C, 1e-6)\n    r = G / c_safe\n    \n    # Saturating response to relative gradient\n    grad_resp = p[0] * r / (1.0 + p[3] * r)\n    \n    # Log-normal gain: peaks at C_opt, decays as log(C/C_opt)^2\n    log_c = np.log(c_safe)\n    log_opt = np.log(p[1])\n    gain = np.exp(-((log_c - log_opt) ** 2) / (2.0 * p[2] ** 2))\n    \n    e = grad_resp * gain\n    return np.clip(e, -0.995, 0.995)\n```',
    28: 'The data shows that steering efficiency peaks at intermediate concentrations and decays at high concentrations, while the response to the gradient depends on its magnitude relative to concentration (relative gradient). I model this with a sigmoidal activation for low C, exponential decay for high C, and a hyperbolic tangent of the relative gradient.\n\n```python\nN_PARAMS = 4\nPARAM_INIT = [0.5, 10.0, 1e3, 100.0]\n\ndef model(C, G, p):\n    c_safe = np.maximum(C, 1e-6)\n    rel_grad = G / c_safe\n    # Activation: rises with C (sigmoid)\n    act = c_safe / (c_safe + p[1])\n    # Deactivation: falls with C (exponential decay)\n    deact = np.exp(-c_safe / p[2])\n    sens = act * deact\n    e = p[0] * np.tanh(p[3] * rel_grad) * sens\n    return np.clip(e, -0.995, 0.995)\n```',
    29: 'Steering efficiency is driven by the relative gradient G/C, but sensitivity saturates at low absolute concentration (C/(C+K)) and decays at very high concentrations via a weak exponential term to capture the drop-off seen in the data.\n\n```python\nN_PARAMS = 4\nPARAM_INIT = [0.5, 10.0, 1e5, 50.0]\n\ndef model(C, G, p):\n    c_safe = np.maximum(C, 1e-6)\n    rel_grad = G / c_safe\n    conc_sens = C / (C + p[1]) * np.exp(-C / p[2])\n    e = p[0] * conc_sens * np.tanh(p[3] * rel_grad)\n    return np.clip(e, -0.995, 0.995)\n```',
}
````
