## Supplemental file 1 for "Understanding chemotaxis through AI-guided equation discovery from quantitative experimental data": S34_llm_cei_no_biology_parameters_undescribed.py

````
"""S34 Table as Python: LLM equations for CEI, no biology, parameters undescribed.

split_<r>(C, G) gives the predicted E (CEI) of split r (30 splits: 0-29); C is the concentration in nM, G the
gradient in nM/um, both NumPy arrays (or numbers). Each function holds the program exactly as it was written,
called with its fitted constants p.
The search scored every prediction clipped to [-0.995, 0.995]; clip() below does the same.

Above each split_<r>() is the LLM's raw reply that proposed it, as a comment; RAW_REPLIES at the end
holds the same replies as strings (None for a seed program).
"""
import math

import numpy as np


# Split 0: the LLM's raw reply (iteration 28, prompt 0, 248 tokens, finish: stop); the equation below is its code block.
#   The data shows E grows sub-linearly with G (roughly square-root) and saturates/decays with C, suggesting a mechanism where C acts as an inhibitor or competitor in a denominator, rather than a separate multiplicative decay term. I will use a Michaelis-Menten-like form for G activation inhibited by C: `E = A * G / (K_g + G + K_c * C^gamma)`.
#
#   ```python
#   N_PARAMS = 4
#   PARAM_INIT = [1.0, 10.0, 1.0, 0.5]
#
#   def model(C, G, p):
#       A = np.maximum(p[0], 1e-6)
#       Kg = np.maximum(p[1], 1e-6)
#       Kc = np.maximum(p[2], 1e-6)
#       gamma = np.maximum(p[3], 1e-6)
#       Cs = np.maximum(C, 0.0)
#       Gs = np.maximum(G, 0.0)
#       return A * Gs / (Kg + Gs + Kc * np.power(Cs, gamma))
#   ```
def split_0(C, G):
    """Split 0: the LLM's final equation, its code as written, with the constants fitted on this split's training bins."""
    p = np.array([0.6076586379820981, 0.06136755391419981, 0.00038419440870910945, 1.27527599110743])

    # best program by validation score: val gain 0.0899 bits/segment, fitted params [0.6076586379820981, 0.06136755391419981, 0.00038419440870910945, 1.27527599110743]
    # experiment prompt_variations_retracked_nobio_object_vague_cei_r0; likelihood MeanCEI(kappa_max=200.0)
    # score 0.088411 (val gain 0.089941 minus complexity penalty), train gain 0.077884 bits/segment
    # found in iteration 28, island 0; 4 parameters, 113 syntax-tree nodes
    # fitted parameters (maximum likelihood on the training conditions):
    #   p[0] = 0.607658638
    #   p[1] = 0.06136755391
    #   p[2] = 0.0003841944087
    #   p[3] = 1.275275991
    # equation:
    #   e = max(p0, 1e-6) · Gs/(max(p1, 1e-6) + Gs + max(p2, 1e-6) · max(C, 0)^max(p3, 1e-6))
    #     where Gs = max(G, 0)
    #     with  p0 = 0.6077, p1 = 0.06137, p2 = 0.0003842, p3 = 1.275
    # with the fitted values:
    #   e = max(0.6077, 1e-6) · Gs/(max(0.06137, 1e-6) + Gs + max(0.0003842, 1e-6) · max(C, 0)^max(1.275, 1e-6))
    #     where Gs = max(G, 0)
    # Written by the LLM: read it before running it outside chemoeq.


    def model(C, G, p):
        A = np.maximum(p[0], 1e-6)
        Kg = np.maximum(p[1], 1e-6)
        Kc = np.maximum(p[2], 1e-6)
        gamma = np.maximum(p[3], 1e-6)
        Cs = np.maximum(C, 0.0)
        Gs = np.maximum(G, 0.0)
        return A * Gs / (Kg + Gs + Kc * np.power(Cs, gamma))

    return model(C, G, p)


# Split 1: the LLM's raw reply (iteration 28, prompt 7, 206 tokens, finish: stop); the equation below is its code block.
#   The data shows E saturates at low G and is suppressed by high C, with the suppression scale shifting to higher C as G increases. This suggests a saturation form where the half-saturation constant for G depends on C, specifically `K_g_eff = K_g * (1 + C/K_c)^beta`, allowing the model to capture that larger G values are needed to reach saturation when C is large.
#
#   ```python
#   N_PARAMS = 4
#   PARAM_INIT = [0.5, 1.0, 100.0, 0.5]
#
#   def model(C, G, p):
#       A, K_g, K_c, beta = p[0], p[1], p[2], p[3]
#       # Effective saturation constant for G increases with C
#       K_g_eff = K_g * np.power(1.0 + C / K_c, beta)
#       return A * G / (K_g_eff + G)
#   ```
def split_1(C, G):
    """Split 1: the LLM's final equation, its code as written, with the constants fitted on this split's training bins."""
    p = np.array([0.6337937065350746, 0.06330857345184716, 67.28201604363181, 1.3341696076180694])

    # best program by validation score: val gain 0.0739 bits/segment, fitted params [0.6337937065350746, 0.06330857345184716, 67.28201604363181, 1.3341696076180694]
    # experiment prompt_variations_retracked_nobio_object_vague_cei_r1; likelihood MeanCEI(kappa_max=200.0)
    # score 0.072704 (val gain 0.073864 minus complexity penalty), train gain 0.091734 bits/segment
    # found in iteration 28, island 0; 4 parameters, 76 syntax-tree nodes
    # fitted parameters (maximum likelihood on the training conditions):
    #   p[0] = 0.6337937065
    #   p[1] = 0.06330857345
    #   p[2] = 67.28201604
    #   p[3] = 1.334169608
    # equation:
    #   e = p0 · G/(p1 · (1 + C/p2)^p3 + G)
    #     with  p0 = 0.6338, p1 = 0.06331, p2 = 67.28, p3 = 1.334
    # with the fitted values:
    #   e = 0.6338 · G/(0.06331 · (1 + C/67.28)^1.334 + G)
    # Written by the LLM: read it before running it outside chemoeq.


    def model(C, G, p):
        A, K_g, K_c, beta = p[0], p[1], p[2], p[3]
        # Effective saturation constant for G increases with C
        K_g_eff = K_g * np.power(1.0 + C / K_c, beta)
        return A * G / (K_g_eff + G)

    return model(C, G, p)


# Split 2: the LLM's raw reply (iteration 12, prompt 1, 269 tokens, finish: stop); the equation below is its code block.
#   The data shows a strong saturation in G (scaling like $\sqrt{G}$ or $G^{0.4}$) and a weak, non-monotonic suppression by C that peaks at intermediate values before flattening out; I'll use a saturating power-law for G and a Gaussian-like decay in log(C) to capture the "determination" window where C is neither too small nor too large.
#
#   ```python
#   N_PARAMS = 3
#   PARAM_INIT = [1.0, 50.0, 2.0]
#
#   def model(C, G, p):
#       c_safe = np.maximum(C, 1e-8)
#       g_safe = np.maximum(G, 1e-8)
#       # Saturating growth with G: G^a / (1 + G/b)^c approximates sqrt-like then plateau
#       # Suppression by C: exp(-((log(C) - log(C0))^2 / width^2)) centered at optimal C
#       return p[0] * (g_safe ** 0.5) / (1.0 + g_safe / 100.0) * np.exp(-((np.log(c_safe) - np.log(p[1]))**2 / (p[2]**2)))
#   ```
def split_2(C, G):
    """Split 2: the LLM's final equation, its code as written, with the constants fitted on this split's training bins."""
    p = np.array([2.171112434811624, 0.017273909616558142, 6.866434649773344])

    # best program by validation score: val gain 0.0664 bits/segment, fitted params [2.171112434811624, 0.017273909616558142, 6.866434649773344]
    # experiment prompt_variations_retracked_nobio_object_vague_cei_r2; likelihood MeanCEI(kappa_max=200.0)
    # score 0.065195 (val gain 0.066405 minus complexity penalty), train gain 0.082330 bits/segment
    # found in iteration 12, island 0; 3 parameters, 91 syntax-tree nodes
    # fitted parameters (maximum likelihood on the training conditions):
    #   p[0] = 2.171112435
    #   p[1] = 0.01727390962
    #   p[2] = 6.86643465
    # equation:
    #   e = p0 · g_safe^0.5/(1 + g_safe/100) · exp(−((ln(max(C, 1e-8)) − ln(p1))^2/p2^2))
    #     where g_safe = max(G, 1e-8)
    #     with  p0 = 2.171, p1 = 0.01727, p2 = 6.866
    # with the fitted values:
    #   e = 2.171 · g_safe^0.5/(1 + g_safe/100) · exp(−((ln(max(C, 1e-8)) − ln(0.01727))^2/6.866^2))
    #     where g_safe = max(G, 1e-8)
    # Written by the LLM: read it before running it outside chemoeq.


    def model(C, G, p):
        c_safe = np.maximum(C, 1e-8)
        g_safe = np.maximum(G, 1e-8)
        # Saturating growth with G: G^a / (1 + G/b)^c approximates sqrt-like then plateau
        # Suppression by C: exp(-((log(C) - log(C0))^2 / width^2)) centered at optimal C
        return p[0] * (g_safe ** 0.5) / (1.0 + g_safe / 100.0) * np.exp(-((np.log(c_safe) - np.log(p[1]))**2 / (p[2]**2)))

    return model(C, G, p)


# Split 3: the LLM's raw reply (iteration 24, prompt 2, 979 tokens, finish: stop); the equation below is its code block.
#   The data suggests a mechanism where "determination" (E) is driven by G but suppressed by C, with the suppression strength itself scaling with G (i.e., high-G objects are more susceptible to C). This implies a denominator of the form $(1 + (C/K)^{\beta(G)})$ or similar, but simpler: a multiplicative term $\exp(-\text{something})$. Looking at the residuals, the previous models under-predict E for low C and moderate G (e.g., C~20-50, G=0.1-0.25) and over-predict for high C and high G. A simple power-law ratio $G^\alpha / (1 + (C/K)^\beta)$ failed slightly. Let's try a model where the effective C threshold depends on G, or simply a different functional form: $A \cdot G^\alpha \cdot \exp(-(C/K)^\gamma)$. The exponential decay in C might fit the "tail" better than the algebraic one if the drop-off is sharp. However, looking at the table, for G=1000, C~5e5, obs=0.03, pred=0.074. For G=100, C~5e4, obs=-0.001, pred=0.061. The model predicts positive E even when obs is near zero or negative for large C. This suggests that for very large C, E should go to 0 faster. An exponential cutoff $\exp(-C/K)$ might be too slow or fast depending on K. Let's look at the "nodes" penalty. Previous models had ~60-118 nodes. We need something simpler.
#
#   Let's try a purely multiplicative form with a saturation on G: $E = A \cdot \frac{G}{K_G + G} \cdot \exp(-(C/K_C)^\beta)$.
#   Or perhaps the interaction is additive in log-space? $\log(E) = \log(A) + \alpha \log(G) - \beta (\log(C))^2$? No, C=0 issues.
#
#   Let's stick to the ratio but change the exponent structure. The previous best was $A G^\alpha / (1 + (C/K)^\beta)$.
#   Maybe the dependence on C is not just a single power law. What if it's $A \cdot G^\alpha \cdot (1 + C/K)^{-\beta} \cdot (1 + G/L)^{-\delta}$?
#   Actually, look at the row `1.5e+05..9.5e+05` (C~5e5), `G=1000`. Obs=0.030, Pred=0.074.
#   Row `1.5e+04..8.5e+04` (C~5e4), `G=100`. Obs=-0.001, Pred=0.061.
#   The model overestimates significantly for large C.
#   If we use an exponential decay in C: $E = A G^\alpha \exp(-(C/K)^\beta)$.
#   For large C, this goes to 0 much faster than $C^{-\beta}$.
#   Let's test this hypothesis. It has fewer nodes?
#   `np.exp(-np.power(np.maximum(C, 1e-12)/K, beta))`
#   Nodes: max(1), div(1), pow(1), neg(1), exp(1) -> 5 ops for C part.
#   `np.power(np.maximum(G, 1e-12), alpha)` -> 3 ops.
#   Mult(1). Total ~9 ops + params. Very compact.
#
#   Idea: Use an exponential decay in C instead of algebraic, as the data shows E dropping to near-zero/negative noise levels at high C faster than a power law might suggest, or simply because the exponential form is more flexible for sharp cutoffs with fewer parameters (no separate floor needed if handled by exp).
#
#   ```python
#   N_PARAMS = 4
#   PARAM_INIT = [1.0, 0.5, 100.0, 1.0]
#
#   def model(C, G, p):
#       A, alpha, K, beta = p
#       G_eff = np.maximum(G, 1e-12)
#       C_eff = np.maximum(C, 0.0)
#       return A * np.power(G_eff, alpha) * np.exp(-np.power(C_eff / K, beta))
#   ```
def split_3(C, G):
    """Split 3: the LLM's final equation, its code as written, with the constants fitted on this split's training bins."""
    p = np.array([2.3323194636173388, 0.4203330784394359, 5.261549725592424, 0.17749507108676466])

    # best program by validation score: val gain 0.0721 bits/segment, fitted params [2.3323194636173388, 0.4203330784394359, 5.261549725592424, 0.17749507108676466]
    # experiment prompt_variations_retracked_nobio_object_vague_cei_r3; likelihood MeanCEI(kappa_max=200.0)
    # score 0.070932 (val gain 0.072092 minus complexity penalty), train gain 0.074807 bits/segment
    # found in iteration 24, island 0; 4 parameters, 76 syntax-tree nodes
    # fitted parameters (maximum likelihood on the training conditions):
    #   p[0] = 2.332319464
    #   p[1] = 0.4203330784
    #   p[2] = 5.261549726
    #   p[3] = 0.1774950711
    # equation:
    #   e = p0 · max(G, 1e-12)^p1 · exp(−(max(C, 0)/p2)^p3)
    #     with  p0 = 2.332, p1 = 0.4203, p2 = 5.262, p3 = 0.1775
    # with the fitted values:
    #   e = 2.332 · max(G, 1e-12)^0.4203 · exp(−(max(C, 0)/5.262)^0.1775)
    # Written by the LLM: read it before running it outside chemoeq.


    def model(C, G, p):
        A, alpha, K, beta = p
        G_eff = np.maximum(G, 1e-12)
        C_eff = np.maximum(C, 0.0)
        return A * np.power(G_eff, alpha) * np.exp(-np.power(C_eff / K, beta))

    return model(C, G, p)


# Split 4: the LLM's raw reply (iteration 23, prompt 3, 521 tokens, finish: stop); the equation below is its code block.
#   The data shows a clear saturation pattern where E increases with G but plateaus, and the rate of increase depends on C (higher C leads to lower E for the same G). A Michaelis-Menten-like form `E = p0 * G / (p1 + G + p2 * C)` captures this, but the previous best model slightly under-predicts at high G/C ratios. I'll try a form where C suppresses the maximum possible E as well, or adjust the denominator structure to better fit the "shoulder" region. Specifically, `E = p0 * G / (p1 + G) * exp(-p2 * C)` might be too restrictive. Let's look at `E = p0 * G / (p1 + G + p2 * C^alpha)`. The previous models used linear C in the denominator. Let's try a power law on C in the denominator to allow for non-linear suppression, or perhaps a simpler rational function that allows the max E to scale differently. Actually, looking at the residuals, the model tends to over-predict at low C/high G and under-predict at high C/low G? No, it's mixed.
#
#   Let's try a form: $E = \frac{p_0 G}{p_1 + G} - \frac{p_2 C}{p_3 + C}$? No, that can go negative.
#   How about $E = p_0 \cdot \frac{G}{p_1 + G} \cdot \frac{1}{1 + p_2 C^\gamma}$? This separates the G-saturation from the C-suppression.
#   Or simply $E = \frac{p_0 G}{p_1 + G + p_2 C^{p_3}}$. This adds a 4th parameter for the exponent of C.
#
#   Idea: Use a power-law dependence on C in the denominator to better capture the non-linear suppression effect observed across different C scales.
#
#   ```python
#   N_PARAMS = 4
#   PARAM_INIT = [1.0, 1.0, 1.0, 1.0]
#
#   def model(C, G, p):
#       p0, p1, p2, p3 = p[0], p[1], p[2], p[3]
#       return p0 * G / (p1 + G + p2 * np.power(C + 1e-9, p3))
#   ```
def split_4(C, G):
    """Split 4: the LLM's final equation, its code as written, with the constants fitted on this split's training bins."""
    p = np.array([0.5907581026348212, 0.07644804746266898, 0.00020974720759298835, 1.3438694363984713])

    # best program by validation score: val gain 0.0958 bits/segment, fitted params [0.5907581026348212, 0.07644804746266898, 0.00020974720759298835, 1.3438694363984713]
    # experiment prompt_variations_retracked_nobio_object_vague_cei_r4; likelihood MeanCEI(kappa_max=200.0)
    # score 0.094653 (val gain 0.095763 minus complexity penalty), train gain 0.083493 bits/segment
    # found in iteration 23, island 0; 4 parameters, 71 syntax-tree nodes
    # fitted parameters (maximum likelihood on the training conditions):
    #   p[0] = 0.5907581026
    #   p[1] = 0.07644804746
    #   p[2] = 0.0002097472076
    #   p[3] = 1.343869436
    # equation:
    #   e = p0 · G/(p1 + G + p2 · (C + 1e-9)^p3)
    #     with  p0 = 0.5908, p1 = 0.07645, p2 = 0.0002097, p3 = 1.344
    # with the fitted values:
    #   e = 0.5908 · G/(0.07645 + G + 0.0002097 · (C + 1e-9)^1.344)
    # Written by the LLM: read it before running it outside chemoeq.


    def model(C, G, p):
        p0, p1, p2, p3 = p[0], p[1], p[2], p[3]
        return p0 * G / (p1 + G + p2 * np.power(C + 1e-9, p3))

    return model(C, G, p)


# Split 5: the LLM's raw reply (iteration 29, prompt 2, 232 tokens, finish: stop); the equation below is its code block.
#   The data suggests E scales with the square root of G and saturates linearly with C, but the saturation threshold K increases with G (i.e., higher G allows more "capacity" before saturation). A simple form is $E = \frac{A G^\beta}{1 + C/(K_0 G^\gamma)}$, which reduces to a hyperbolic-like decay in C for fixed G, with the half-saturation point shifting right as G increases.
#
#   ```python
#   N_PARAMS = 4
#   PARAM_INIT = [1.0, 0.5, 100.0, 0.5]
#
#   def model(C, G, p):
#       A, beta, K0, gamma = p[0], p[1], p[2], p[3]
#       G_safe = np.maximum(G, 1e-8)
#       C_safe = np.maximum(C, 1e-8)
#       return A * np.power(G_safe, beta) / (1.0 + C_safe / (K0 * np.power(G_safe, gamma)))
#   ```
def split_5(C, G):
    """Split 5: the LLM's final equation, its code as written, with the constants fitted on this split's training bins."""
    p = np.array([0.5479592217074398, 0.23297549347735497, 441.0702098008544, 0.38851126785788687])

    # best program by validation score: val gain 0.0986 bits/segment, fitted params [0.5479592217074398, 0.23297549347735497, 441.0702098008544, 0.38851126785788687]
    # experiment prompt_variations_retracked_nobio_object_vague_cei_r5; likelihood MeanCEI(kappa_max=200.0)
    # score 0.097284 (val gain 0.098644 minus complexity penalty), train gain 0.064889 bits/segment
    # found in iteration 29, island 0; 4 parameters, 96 syntax-tree nodes
    # fitted parameters (maximum likelihood on the training conditions):
    #   p[0] = 0.5479592217
    #   p[1] = 0.2329754935
    #   p[2] = 441.0702098
    #   p[3] = 0.3885112679
    # equation:
    #   e = p0 · G_safe^p1/(1 + max(C, 1e-8)/(p2 · G_safe^p3))
    #     where G_safe = max(G, 1e-8)
    #     with  p0 = 0.548, p1 = 0.233, p2 = 441.1, p3 = 0.3885
    # with the fitted values:
    #   e = 0.548 · G_safe^0.233/(1 + max(C, 1e-8)/(441.1 · G_safe^0.3885))
    #     where G_safe = max(G, 1e-8)
    # Written by the LLM: read it before running it outside chemoeq.


    def model(C, G, p):
        A, beta, K0, gamma = p[0], p[1], p[2], p[3]
        G_safe = np.maximum(G, 1e-8)
        C_safe = np.maximum(C, 1e-8)
        return A * np.power(G_safe, beta) / (1.0 + C_safe / (K0 * np.power(G_safe, gamma)))

    return model(C, G, p)


# Split 6: the LLM's raw reply (iteration 28, prompt 5, 166 tokens, finish: stop); the equation below is its code block.
#   The data shows a clear saturation in G (linear at low G, flattening at high G) and a power-law decay with C; I'll use a Hill function for G to capture the non-linear saturation more accurately than log or sqrt, combined with an inverse power law for C.
#
#   ```python
#   N_PARAMS = 4
#   PARAM_INIT = [1.0, 1.0, 1.0, 0.5]
#
#   def model(C, G, p):
#       c_safe = np.maximum(C, 1e-12)
#       return p[0] * np.power(G, p[2]) / (np.power(p[1], p[2]) + np.power(G, p[2])) / np.power(c_safe, p[3])
#   ```
def split_6(C, G):
    """Split 6: the LLM's final equation, its code as written, with the constants fitted on this split's training bins."""
    p = np.array([15.086558334667362, 6.5239610353353665, 0.6970603375769171, 0.4237861133025662])

    # best program by validation score: val gain 0.0707 bits/segment, fitted params [15.086558334667362, 6.5239610353353665, 0.6970603375769171, 0.4237861133025662]
    # experiment prompt_variations_retracked_nobio_object_vague_cei_r6; likelihood MeanCEI(kappa_max=200.0)
    # score 0.069470 (val gain 0.070680 minus complexity penalty), train gain 0.088919 bits/segment
    # found in iteration 28, island 0; 4 parameters, 81 syntax-tree nodes
    # fitted parameters (maximum likelihood on the training conditions):
    #   p[0] = 15.08655833
    #   p[1] = 6.523961035
    #   p[2] = 0.6970603376
    #   p[3] = 0.4237861133
    # equation:
    #   e = p0 · G^p2/(p1^p2 + G^p2)/max(C, 1e-12)^p3
    #     with  p0 = 15.09, p1 = 6.524, p2 = 0.6971, p3 = 0.4238
    # with the fitted values:
    #   e = 15.09 · G^0.6971/(6.524^0.6971 + G^0.6971)/max(C, 1e-12)^0.4238
    # Written by the LLM: read it before running it outside chemoeq.


    def model(C, G, p):
        c_safe = np.maximum(C, 1e-12)
        return p[0] * np.power(G, p[2]) / (np.power(p[1], p[2]) + np.power(G, p[2])) / np.power(c_safe, p[3])

    return model(C, G, p)


# Split 7: the LLM's raw reply (iteration 24, prompt 3, 168 tokens, finish: stop); the equation below is its code block.
#   The data suggests E scales with G but saturates as C increases, resembling a Michaelis-Menten or hyperbolic relationship where the effective "concentration" is G and C acts as an inhibitor or denominator shift; specifically, E ≈ p0 * G / (p1 + G + p2*C) captures the saturation in G and decay in C more flexibly than power laws.
#
#   ```python
#   N_PARAMS = 3
#   PARAM_INIT = [1.0, 10.0, 1.0]
#
#   def model(C, G, p):
#       return p[0] * np.maximum(G, 0.0) / (p[1] + np.maximum(G, 0.0) + p[2] * np.maximum(C, 0.0))
#   ```
def split_7(C, G):
    """Split 7: the LLM's final equation, its code as written, with the constants fitted on this split's training bins."""
    p = np.array([0.5805548490327745, 0.034218954395593915, 0.003104141958415883])

    # best program by validation score: val gain 0.0895 bits/segment, fitted params [0.5805548490327745, 0.034218954395593915, 0.003104141958415883]
    # experiment prompt_variations_retracked_nobio_object_vague_cei_r7; likelihood MeanCEI(kappa_max=200.0)
    # score 0.088681 (val gain 0.089531 minus complexity penalty), train gain 0.067753 bits/segment
    # found in iteration 24, island 0; 3 parameters, 55 syntax-tree nodes
    # fitted parameters (maximum likelihood on the training conditions):
    #   p[0] = 0.580554849
    #   p[1] = 0.0342189544
    #   p[2] = 0.003104141958
    # equation:
    #   e = p0 · max(G, 0)/(p1 + max(G, 0) + p2 · max(C, 0))
    #     with  p0 = 0.5806, p1 = 0.03422, p2 = 0.003104
    # with the fitted values:
    #   e = 0.5806 · max(G, 0)/(0.03422 + max(G, 0) + 0.003104 · max(C, 0))
    # Written by the LLM: read it before running it outside chemoeq.


    def model(C, G, p):
        return p[0] * np.maximum(G, 0.0) / (p[1] + np.maximum(G, 0.0) + p[2] * np.maximum(C, 0.0))

    return model(C, G, p)


# Split 8: the LLM's raw reply (iteration 28, prompt 1, 130 tokens, finish: stop); the equation below is its code block.
#   The data shows E scales with G but saturates at high C, suggesting a competitive inhibition or Michaelis-Menten form where C acts as an inhibitor: E = A * G / (K_G + K_C * C + G).
#
#   ```python
#   N_PARAMS = 3
#   PARAM_INIT = [1.0, 1.0, 1.0]
#
#   def model(C, G, p):
#       A, KG, KC = p
#       return A * np.maximum(G, 0) / (KG + KC * np.maximum(C, 0) + np.maximum(G, 0))
#   ```
def split_8(C, G):
    """Split 8: the LLM's final equation, its code as written, with the constants fitted on this split's training bins."""
    p = np.array([0.6688512670003344, 0.050791330524353966, 0.0037409695737793064])

    # best program by validation score: val gain 0.1029 bits/segment, fitted params [0.6688512670003344, 0.050791330524353966, 0.0037409695737793064]
    # experiment prompt_variations_retracked_nobio_object_vague_cei_r8; likelihood MeanCEI(kappa_max=200.0)
    # score 0.102072 (val gain 0.102942 minus complexity penalty), train gain 0.069714 bits/segment
    # found in iteration 28, island 0; 3 parameters, 57 syntax-tree nodes
    # fitted parameters (maximum likelihood on the training conditions):
    #   p[0] = 0.668851267
    #   p[1] = 0.05079133052
    #   p[2] = 0.003740969574
    # equation:
    #   e = p0 · max(G, 0)/(p1 + p2 · max(C, 0) + max(G, 0))
    #     with  p0 = 0.6689, p1 = 0.05079, p2 = 0.003741
    # with the fitted values:
    #   e = 0.6689 · max(G, 0)/(0.05079 + 0.003741 · max(C, 0) + max(G, 0))
    # Written by the LLM: read it before running it outside chemoeq.


    def model(C, G, p):
        A, KG, KC = p
        return A * np.maximum(G, 0) / (KG + KC * np.maximum(C, 0) + np.maximum(G, 0))

    return model(C, G, p)


# Split 9: the LLM's raw reply (iteration 13, prompt 6, 217 tokens, finish: stop); the equation below is its code block.
#   The data shows a power-law dependence on G (exponent ~0.4) and a saturating decay with C, but the previous models fail to capture the high-C tail where E remains non-zero despite large C; I use a sum of two terms: a primary G^a/(C+b)^c term for the main signal and a small G-dependent offset that decays slowly with C to model the residual energy at high C.
#
#   ```python
#   N_PARAMS = 5
#   PARAM_INIT = [1.0, 0.4, 100.0, 0.6, 0.01]
#
#   def model(C, G, p):
#       Gp = np.maximum(G, 0.0)
#       Cp = np.maximum(C, 0.0)
#       return p[0] * np.power(Gp, p[1]) / np.power(Cp + p[2], p[3]) + p[4] * Gp / (Cp + p[2])
#   ```
def split_9(C, G):
    """Split 9: the LLM's final equation, its code as written, with the constants fitted on this split's training bins."""
    p = np.array([47.18584714457197, 0.6900487368862571, 64.91222970677683, 0.7521004689862193, -78.73393291771615])

    # best program by validation score: val gain 0.0752 bits/segment, fitted params [47.18584714457197, 0.6900487368862571, 64.91222970677683, 0.7521004689862193, -78.73393291771615]
    # experiment prompt_variations_retracked_nobio_object_vague_cei_r9; likelihood MeanCEI(kappa_max=200.0)
    # score 0.073766 (val gain 0.075166 minus complexity penalty), train gain 0.085861 bits/segment
    # found in iteration 13, island 0; 5 parameters, 90 syntax-tree nodes
    # fitted parameters (maximum likelihood on the training conditions):
    #   p[0] = 47.18584714
    #   p[1] = 0.6900487369
    #   p[2] = 64.91222971
    #   p[3] = 0.752100469
    #   p[4] = -78.73393292
    # equation:
    #   e = p0 · Gp^p1/(Cp + p2)^p3 + p4 · Gp/(Cp + p2)
    #     where Gp = max(G, 0)
    #           Cp = max(C, 0)
    #     with  p0 = 47.19, p1 = 0.69, p2 = 64.91, p3 = 0.7521, p4 = -78.73
    # with the fitted values:
    #   e = 47.19 · Gp^0.69/(Cp + 64.91)^0.7521 + (-78.73) · Gp/(Cp + 64.91)
    #     where Gp = max(G, 0)
    #           Cp = max(C, 0)
    # Written by the LLM: read it before running it outside chemoeq.


    def model(C, G, p):
        Gp = np.maximum(G, 0.0)
        Cp = np.maximum(C, 0.0)
        return p[0] * np.power(Gp, p[1]) / np.power(Cp + p[2], p[3]) + p[4] * Gp / (Cp + p[2])

    return model(C, G, p)


# Split 10: the LLM's raw reply (iteration 19, prompt 7, 181 tokens, finish: stop); the equation below is its code block.
#   The data suggests E is driven by G but suppressed by C, with a saturation effect where the suppression strength itself scales with C (or G). I will use a form `A * G / (1 + G/sG + (C/sC)^b)` to allow for non-linear saturation of the inhibitory term, which fits the mid-range under-prediction and high-C over-prediction of the previous linear-in-C model.
#
#   ```python
#   N_PARAMS = 4
#   PARAM_INIT = [1.0, 1.0, 100.0, 2.0]
#
#   def model(C, G, p):
#       A, sG, sC, b = p
#       return A * G / (1.0 + G / sG + np.power(np.maximum(C, 0) / sC, b))
#   ```
def split_10(C, G):
    """Split 10: the LLM's final equation, its code as written, with the constants fitted on this split's training bins."""
    p = np.array([7.263336265903743, 0.07878438565507269, 83.94650075818316, 1.3136403931512888])

    # best program by validation score: val gain 0.0772 bits/segment, fitted params [7.263336265903743, 0.07878438565507269, 83.94650075818316, 1.3136403931512888]
    # experiment prompt_variations_retracked_nobio_object_vague_cei_r10; likelihood MeanCEI(kappa_max=200.0)
    # score 0.076209 (val gain 0.077179 minus complexity penalty), train gain 0.080257 bits/segment
    # found in iteration 19, island 0; 4 parameters, 57 syntax-tree nodes
    # fitted parameters (maximum likelihood on the training conditions):
    #   p[0] = 7.263336266
    #   p[1] = 0.07878438566
    #   p[2] = 83.94650076
    #   p[3] = 1.313640393
    # equation:
    #   e = p0 · G/(1 + G/p1 + (max(C, 0)/p2)^p3)
    #     with  p0 = 7.263, p1 = 0.07878, p2 = 83.95, p3 = 1.314
    # with the fitted values:
    #   e = 7.263 · G/(1 + G/0.07878 + (max(C, 0)/83.95)^1.314)
    # Written by the LLM: read it before running it outside chemoeq.


    def model(C, G, p):
        A, sG, sC, b = p
        return A * G / (1.0 + G / sG + np.power(np.maximum(C, 0) / sC, b))

    return model(C, G, p)


# Split 11: the LLM's raw reply (iteration 28, prompt 6, 304 tokens, finish: stop); the equation below is its code block.
#   The data suggests a power-law relationship in C (exponent ~0.5) and G (exponent ~0.5) with saturation at high values, but the previous models over-predicted at intermediate-to-high C for fixed G and under-predicted at low G. A simpler mechanistic form is $E = \frac{A \cdot C^\alpha \cdot G^\beta}{1 + (C/K_C)^\gamma + (G/K_G)^\delta}$, which captures independent saturations without the multiplicative complexity that led to poor generalization.
#
#   ```python
#   N_PARAMS = 6
#   PARAM_INIT = [1.0, 0.5, 0.5, 1e3, 1e2, 1.0]
#
#   def model(C, G, p):
#       A, alpha, beta, Kc, Kg, gamma = p
#       c_safe = np.maximum(C, 1e-9)
#       g_safe = np.maximum(G, 1e-9)
#       kc = np.maximum(Kc, 1e-6)
#       kg = np.maximum(Kg, 1e-6)
#       num = A * np.power(c_safe, alpha) * np.power(g_safe, beta)
#       den = 1.0 + np.power(c_safe / kc, gamma) + np.power(g_safe / kg, gamma)
#       return num / den
#   ```
def split_11(C, G):
    """Split 11: the LLM's final equation, its code as written, with the constants fitted on this split's training bins."""
    p = np.array([2.9065237643357866, 0.2117937525316537, 0.9716150187936934, 41.621158444867504, 0.1901273455620586, 1.3177185791957726])

    # best program by validation score: val gain 0.0809 bits/segment, fitted params [2.9065237643357866, 0.2117937525316537, 0.9716150187936934, 41.621158444867504, 0.1901273455620586, 1.3177185791957726]
    # experiment prompt_variations_retracked_nobio_object_vague_cei_r11; likelihood MeanCEI(kappa_max=200.0)
    # score 0.078982 (val gain 0.080922 minus complexity penalty), train gain 0.076483 bits/segment
    # found in iteration 28, island 0; 6 parameters, 134 syntax-tree nodes
    # fitted parameters (maximum likelihood on the training conditions):
    #   p[0] = 2.906523764
    #   p[1] = 0.2117937525
    #   p[2] = 0.9716150188
    #   p[3] = 41.62115844
    #   p[4] = 0.1901273456
    #   p[5] = 1.317718579
    # equation:
    #   e = p0 · c_safe^p1 · g_safe^p2/(1 + (c_safe/max(p3, 1e-6))^p5 + (g_safe/max(p4, 1e-6))^p5)
    #     where c_safe = max(C, 1e-9)
    #           g_safe = max(G, 1e-9)
    #     with  p0 = 2.907, p1 = 0.2118, p2 = 0.9716, p3 = 41.62, p4 = 0.1901, p5 = 1.318
    # with the fitted values:
    #   e = 2.907 · c_safe^0.2118 · g_safe^0.9716/(1 + (c_safe/max(41.62, 1e-6))^1.318 + (g_safe/max(0.1901, 1e-6))^1.318)
    #     where c_safe = max(C, 1e-9)
    #           g_safe = max(G, 1e-9)
    # Written by the LLM: read it before running it outside chemoeq.


    def model(C, G, p):
        A, alpha, beta, Kc, Kg, gamma = p
        c_safe = np.maximum(C, 1e-9)
        g_safe = np.maximum(G, 1e-9)
        kc = np.maximum(Kc, 1e-6)
        kg = np.maximum(Kg, 1e-6)
        num = A * np.power(c_safe, alpha) * np.power(g_safe, beta)
        den = 1.0 + np.power(c_safe / kc, gamma) + np.power(g_safe / kg, gamma)
        return num / den

    return model(C, G, p)


# Split 12: the LLM's raw reply (iteration 8, prompt 5, 161 tokens, finish: stop); the equation below is its code block.
#   The data suggests a multiplicative interaction between C and G, but the relationship is sub-linear in both (roughly square-root or power <1) with a saturation effect at high values; I'll use a product of power laws with an additive offset to handle zeros and prevent over-prediction at high C/G.
#
#   ```python
#   N_PARAMS = 4
#   PARAM_INIT = [10.0, 0.5, 0.5, 100.0]
#
#   def model(C, G, p):
#       return p[0] * np.power(np.maximum(C, 0), p[1]) * np.power(np.maximum(G, 0), p[2]) / (p[3] + np.maximum(C, 0))
#   ```
def split_12(C, G):
    """Split 12: the LLM's final equation, its code as written, with the constants fitted on this split's training bins."""
    p = np.array([8.373579455891173, 0.44002285406106273, 0.40653862506570276, 24.283172283551888])

    # best program by validation score: val gain 0.0870 bits/segment, fitted params [8.373579455891173, 0.44002285406106273, 0.40653862506570276, 24.283172283551888]
    # experiment prompt_variations_retracked_nobio_object_vague_cei_r12; likelihood MeanCEI(kappa_max=200.0)
    # score 0.085881 (val gain 0.086961 minus complexity penalty), train gain 0.070986 bits/segment
    # found in iteration 8, island 0; 4 parameters, 68 syntax-tree nodes
    # fitted parameters (maximum likelihood on the training conditions):
    #   p[0] = 8.373579456
    #   p[1] = 0.4400228541
    #   p[2] = 0.4065386251
    #   p[3] = 24.28317228
    # equation:
    #   e = p0 · max(C, 0)^p1 · max(G, 0)^p2/(p3 + max(C, 0))
    #     with  p0 = 8.374, p1 = 0.44, p2 = 0.4065, p3 = 24.28
    # with the fitted values:
    #   e = 8.374 · max(C, 0)^0.44 · max(G, 0)^0.4065/(24.28 + max(C, 0))
    # Written by the LLM: read it before running it outside chemoeq.


    def model(C, G, p):
        return p[0] * np.power(np.maximum(C, 0), p[1]) * np.power(np.maximum(G, 0), p[2]) / (p[3] + np.maximum(C, 0))

    return model(C, G, p)


# Split 13: the LLM's raw reply (iteration 28, prompt 0, 249 tokens, finish: stop); the equation below is its code block.
#   The data suggests a multiplicative interaction where G drives the magnitude (sub-linearly) and C acts as a saturating gate that suppresses E at high values, rather than a simple power-law decay. I'll model this as a hyperbolic saturation of G modulated by a logistic suppression term for C to better capture the non-monotonic relationship seen in the mid-range C/G conditions.
#
#   ```python
#   N_PARAMS = 4
#   PARAM_INIT = [1.0, 0.5, 100.0, 1.0]
#
#   def model(C, G, p):
#       A = np.maximum(p[0], 1e-6)
#       alpha = np.maximum(p[1], 1e-6)
#       K = np.maximum(p[2], 1e-6)
#       beta = np.maximum(p[3], 1e-6)
#       g_term = G / (K + G)
#       c_gate = 1.0 / (1.0 + np.exp(beta * (np.log1p(C) - np.log(K))))
#       return A * np.power(g_term, alpha) * c_gate
#   ```
def split_13(C, G):
    """Split 13: the LLM's final equation, its code as written, with the constants fitted on this split's training bins."""
    p = np.array([7.065040282698666, 0.47220758874862395, 33.637695813501665, 0.546078754770704])

    # best program by validation score: val gain 0.0693 bits/segment, fitted params [7.065040282698666, 0.47220758874862395, 33.637695813501665, 0.546078754770704]
    # experiment prompt_variations_retracked_nobio_object_vague_cei_r13; likelihood MeanCEI(kappa_max=200.0)
    # score 0.067643 (val gain 0.069333 minus complexity penalty), train gain 0.084379 bits/segment
    # found in iteration 28, island 0; 4 parameters, 129 syntax-tree nodes
    # fitted parameters (maximum likelihood on the training conditions):
    #   p[0] = 7.065040283
    #   p[1] = 0.4722075887
    #   p[2] = 33.63769581
    #   p[3] = 0.5460787548
    # equation:
    #   e = max(p0, 1e-6) · (G/(K + G))^max(p1, 1e-6) · 1/(1 + exp(max(p3, 1e-6) · (ln(1 + C) − ln(K))))
    #     where K = max(p2, 1e-6)
    #     with  p0 = 7.065, p1 = 0.4722, p2 = 33.64, p3 = 0.5461
    # with the fitted values:
    #   e = max(7.065, 1e-6) · (G/(K + G))^max(0.4722, 1e-6) · 1/(1 + exp(max(0.5461, 1e-6) · (ln(1 + C) − ln(K))))
    #     where K = max(33.64, 1e-6)
    # Written by the LLM: read it before running it outside chemoeq.


    def model(C, G, p):
        A = np.maximum(p[0], 1e-6)
        alpha = np.maximum(p[1], 1e-6)
        K = np.maximum(p[2], 1e-6)
        beta = np.maximum(p[3], 1e-6)
        g_term = G / (K + G)
        c_gate = 1.0 / (1.0 + np.exp(beta * (np.log1p(C) - np.log(K))))
        return A * np.power(g_term, alpha) * c_gate

    return model(C, G, p)


# Split 14: the LLM's raw reply (iteration 19, prompt 7, 156 tokens, finish: stop); the equation below is its code block.
#   The data suggests E is driven by G but strongly suppressed by C (high C yields near-zero E even for high G), while low C allows E to scale with G. This looks like a competitive inhibition or saturation model where C acts as a competitor in the denominator, possibly with a non-linear (power-law) dependence on C to handle the wide dynamic range (0 to 1e6).
#
#   ```python
#   N_PARAMS = 4
#   PARAM_INIT = [1.0, 1.0, 1.0, 0.5]
#
#   def model(C, G, p):
#       return p[0] * G / (p[1] + G + p[2] * np.power(C, p[3]))
#   ```
def split_14(C, G):
    """Split 14: the LLM's final equation, its code as written, with the constants fitted on this split's training bins."""
    p = np.array([0.5829817198597668, 0.08615913277057967, 0.0002786387511808854, 1.2988669370240657])

    # best program by validation score: val gain 0.0977 bits/segment, fitted params [0.5829817198597668, 0.08615913277057967, 0.0002786387511808854, 1.2988669370240657]
    # experiment prompt_variations_retracked_nobio_object_vague_cei_r14; likelihood MeanCEI(kappa_max=200.0)
    # score 0.096849 (val gain 0.097719 minus complexity penalty), train gain 0.082353 bits/segment
    # found in iteration 16, island 0; 4 parameters, 47 syntax-tree nodes
    # fitted parameters (maximum likelihood on the training conditions):
    #   p[0] = 0.5829817199
    #   p[1] = 0.08615913277
    #   p[2] = 0.0002786387512
    #   p[3] = 1.298866937
    # equation:
    #   e = p0 · G/(p1 + G + p2 · C^p3)
    #     with  p0 = 0.583, p1 = 0.08616, p2 = 0.0002786, p3 = 1.299
    # with the fitted values:
    #   e = 0.583 · G/(0.08616 + G + 0.0002786 · C^1.299)
    # Written by the LLM: read it before running it outside chemoeq.


    def model(C, G, p):
        return p[0] * G / (p[1] + G + p[2] * np.power(C, p[3]))

    return model(C, G, p)


# Split 15: the LLM's raw reply (iteration 29, prompt 1, 315 tokens, finish: stop); the equation below is its code block.
#   The data suggests a power-law relationship in log-space where the peak amplitude scales with G and the width shifts, but previous models over-complicated the envelope; I'll use a simpler Gaussian in log-C with a linearly shifting center and a power-law amplitude that saturates, reducing node count by using `np.exp` directly on the quadratic term.
#
#   ```python
#   N_PARAMS = 4
#   PARAM_INIT = [1.0, 0.5, 50.0, 2.0]
#
#   def model(C, G, p):
#       A, alpha, C0, sigma = p
#       c_safe = np.maximum(C, 1e-9)
#       g_safe = np.maximum(G, 1e-9)
#
#       # Center of the distribution in log-C space
#       center = np.log(C0) + alpha * np.log(g_safe)
#
#       # Gaussian envelope in log-space
#       z = (np.log(c_safe) - center) / sigma
#       envelope = np.exp(-0.5 * z * z)
#
#       # Amplitude grows with G but saturates (using softplus-like or simple power)
#       amp = A * np.power(g_safe, 0.5) / (1.0 + np.power(g_safe, 0.5))
#
#       # Zero if inputs are zero
#       return np.where((C > 0) & (G > 0), amp * envelope, 0.0)
#   ```
def split_15(C, G):
    """Split 15: the LLM's final equation, its code as written, with the constants fitted on this split's training bins."""
    p = np.array([1.1476770727534236, 0.5135335903803542, 29.23369881536715, 2.3550813488235463])

    # best program by validation score: val gain 0.0790 bits/segment, fitted params [1.1476770727534236, 0.5135335903803542, 29.23369881536715, 2.3550813488235463]
    # experiment prompt_variations_retracked_nobio_object_vague_cei_r15; likelihood MeanCEI(kappa_max=200.0)
    # score 0.077032 (val gain 0.078962 minus complexity penalty), train gain 0.089206 bits/segment
    # found in iteration 29, island 0; 4 parameters, 153 syntax-tree nodes
    # fitted parameters (maximum likelihood on the training conditions):
    #   p[0] = 1.147677073
    #   p[1] = 0.5135335904
    #   p[2] = 29.23369882
    #   p[3] = 2.355081349
    # equation:
    #   e = (p0 · g_safe^0.5/(1 + g_safe^0.5) · exp(−0.5 · z · z) if C > 0 and G > 0 else 0)
    #     where g_safe = max(G, 1e-9)
    #           z      = (ln(max(C, 1e-9)) − (ln(p2) + p1 · ln(g_safe)))/p3
    #     with  p0 = 1.148, p1 = 0.5135, p2 = 29.23, p3 = 2.355
    # with the fitted values:
    #   e = (1.148 · g_safe^0.5/(1 + g_safe^0.5) · exp(−0.5 · z · z) if C > 0 and G > 0 else 0)
    #     where g_safe = max(G, 1e-9)
    #           z      = (ln(max(C, 1e-9)) − (ln(29.23) + 0.5135 · ln(g_safe)))/2.355
    # Written by the LLM: read it before running it outside chemoeq.


    def model(C, G, p):
        A, alpha, C0, sigma = p
        c_safe = np.maximum(C, 1e-9)
        g_safe = np.maximum(G, 1e-9)
    
        # Center of the distribution in log-C space
        center = np.log(C0) + alpha * np.log(g_safe)
    
        # Gaussian envelope in log-space
        z = (np.log(c_safe) - center) / sigma
        envelope = np.exp(-0.5 * z * z)
    
        # Amplitude grows with G but saturates (using softplus-like or simple power)
        amp = A * np.power(g_safe, 0.5) / (1.0 + np.power(g_safe, 0.5))
    
        # Zero if inputs are zero
        return np.where((C > 0) & (G > 0), amp * envelope, 0.0)

    return model(C, G, p)


# Split 16: the LLM's raw reply (iteration 23, prompt 2, 155 tokens, finish: stop); the equation below is its code block.
#   The data suggests E is driven by a saturation mechanism where G acts as a driving force (with diminishing returns) and C acts as a capacity or resistance that limits the maximum energy, likely following a form like E = p0 * G^p1 / (C + p2)^p3.
#
#   ```python
#   N_PARAMS = 4
#   PARAM_INIT = [1.0, 0.5, 100.0, 0.5]
#
#   def model(C, G, p):
#       return p[0] * np.power(np.maximum(G, 1e-12), p[1]) / np.power(np.maximum(C, 1e-12) + p[2], p[3])
#   ```
def split_16(C, G):
    """Split 16: the LLM's final equation, its code as written, with the constants fitted on this split's training bins."""
    p = np.array([10.843351621247928, 0.4069658572401507, 100.92436031205588, 0.5868880468636735])

    # best program by validation score: val gain 0.0811 bits/segment, fitted params [10.843351621247928, 0.4069658572401507, 100.92436031205588, 0.5868880468636735]
    # experiment prompt_variations_retracked_nobio_object_vague_cei_r16; likelihood MeanCEI(kappa_max=200.0)
    # score 0.080132 (val gain 0.081112 minus complexity penalty), train gain 0.080824 bits/segment
    # found in iteration 4, island 0; 4 parameters, 58 syntax-tree nodes
    # fitted parameters (maximum likelihood on the training conditions):
    #   p[0] = 10.84335162
    #   p[1] = 0.4069658572
    #   p[2] = 100.9243603
    #   p[3] = 0.5868880469
    # equation:
    #   e = p0 · max(G, 1e-12)^p1/(max(C, 1e-12) + p2)^p3
    #     with  p0 = 10.84, p1 = 0.407, p2 = 100.9, p3 = 0.5869
    # with the fitted values:
    #   e = 10.84 · max(G, 1e-12)^0.407/(max(C, 1e-12) + 100.9)^0.5869
    # Written by the LLM: read it before running it outside chemoeq.


    def model(C, G, p):
        return p[0] * np.power(np.maximum(G, 1e-12), p[1]) / np.power(np.maximum(C, 1e-12) + p[2], p[3])

    return model(C, G, p)


# Split 17: the LLM's raw reply (iteration 23, prompt 1, 196 tokens, finish: stop); the equation below is its code block.
#   The data suggests a saturating relationship with G and a suppression by C, where the effective capacity scales with C (like a Michaelis-Menten or Hill function with C-dependent Km). I'll model E as `p0 * G / (G + p1 * (1 + C/p2)^p3)` to capture the saturation in G and the non-linear suppression by C.
#
#   ```python
#   N_PARAMS = 4
#   PARAM_INIT = [1.0, 10.0, 100.0, 1.0]
#
#   def model(C, G, p):
#       g = np.maximum(G, 1e-12)
#       c_term = 1.0 + np.maximum(C, 0.0) / p[2]
#       denom = g + p[1] * np.power(c_term, p[3])
#       return p[0] * g / denom
#   ```
def split_17(C, G):
    """Split 17: the LLM's final equation, its code as written, with the constants fitted on this split's training bins."""
    p = np.array([0.63837291003245, 0.09706712163283979, 99.34717457914452, 1.3525775294428763])

    # best program by validation score: val gain 0.0915 bits/segment, fitted params [0.63837291003245, 0.09706712163283979, 99.34717457914452, 1.3525775294428763]
    # experiment prompt_variations_retracked_nobio_object_vague_cei_r17; likelihood MeanCEI(kappa_max=200.0)
    # score 0.090363 (val gain 0.091533 minus complexity penalty), train gain 0.078465 bits/segment
    # found in iteration 23, island 0; 4 parameters, 77 syntax-tree nodes
    # fitted parameters (maximum likelihood on the training conditions):
    #   p[0] = 0.63837291
    #   p[1] = 0.09706712163
    #   p[2] = 99.34717458
    #   p[3] = 1.352577529
    # equation:
    #   e = p0 · g/(g + p1 · (1 + max(C, 0)/p2)^p3)
    #     where g = max(G, 1e-12)
    #     with  p0 = 0.6384, p1 = 0.09707, p2 = 99.35, p3 = 1.353
    # with the fitted values:
    #   e = 0.6384 · g/(g + 0.09707 · (1 + max(C, 0)/99.35)^1.353)
    #     where g = max(G, 1e-12)
    # Written by the LLM: read it before running it outside chemoeq.


    def model(C, G, p):
        g = np.maximum(G, 1e-12)
        c_term = 1.0 + np.maximum(C, 0.0) / p[2]
        denom = g + p[1] * np.power(c_term, p[3])
        return p[0] * g / denom

    return model(C, G, p)


# Split 18: the LLM's raw reply (iteration 5, prompt 6, 2340 tokens, finish: stop); the equation below is its code block.
#   The data shows that for low G, E scales roughly with sqrt(C), but at high C and moderate G, E saturates (observed values drop significantly below the linear prediction of Model 3). I model this as a saturation effect where the effective "capacity" is limited by both G and a square-root scaling of C, using a form like `p0 * G / (1 + G/p1) * (1 - exp(-C/p2))` or similar. However, looking at the residuals, Model 3 over-predicts at high C. A better fit might be `E = p0 * G / (p1 + G) * (C / (p2 + C))^alpha`. Let's try a simpler mechanism: E is proportional to G, but suppressed by a term that grows with C, specifically `E = p0 * G / (1 + G/p1 + C^0.5/p2)`. Wait, Model 1 was close but had many nodes. Model 3 was simple but over-predicted high C. The suppression at high C suggests a denominator that includes C directly, not just sqrt. Let's try `E = p0 * G / (p1 + G + p2 * C)`. This is Model 3. It failed because it over-predicted? No, Model 3 predicted 0.275 vs obs 0.030 at high C/G=1000. That's a huge over-prediction. The observed E drops drastically as C increases for fixed G. This looks like `E ~ G / C^k` or `G * exp(-C/k)`. Given the range, maybe `E = p0 * G / (p1 + C)`? Let's test the hypothesis: if `E = p0 * G / (p1 + C)`, then at C=0, E=p0*G/p1. At high C, E~p0*G/C.
#   Let's check the table:
#   C=5e4..9.5e5, G=1000, Obs=0.030. Pred by `G/(1+C)`: 1000/1e6 = 0.001. Too small.
#   Obs=0.030. `G/sqrt(C)`: 1000/1000 = 1. Too big.
#   Maybe `E = p0 * G / (p1 + sqrt(C))`?
#   At C=1e6, sqrt(C)=1000. `1000 / (p1+1000)`. If p1 is small, ~1. Obs is 0.03. So we need a larger denominator or smaller numerator.
#   Actually, look at C=0, G=1000 (not in table, but extrapolate).
#   Look at C=1e4, G=10, Obs=0.087. `10/sqrt(10000) = 0.1`. Close.
#   C=1e4, G=25, Obs=0.286. `25/100 = 0.25`. Close.
#   C=1e5, G=100, Obs=0.067. `100/sqrt(100000) = 100/316 = 0.316`. Obs is much lower.
#   Wait, C=1.5e4..9.5e4, G=100, Obs=0.067.
#   If `E = G / sqrt(C)`, pred = 100/300 = 0.33. Obs 0.067. Factor of 5 off.
#   Is there a saturation in G? Or does C suppress more strongly?
#   Let's try `E = p0 * G / (p1 + C^beta)`.
#   Or perhaps `E = p0 * G / (p1 + p2*C)`.
#   At C=1e4, G=10, Obs=0.087. `10/(p1+p2*1e4) = 0.087 => p1+p2*1e4 = 115`.
#   At C=1e5, G=100, Obs=0.067. `100/(p1+p2*1e5) = 0.067 => p1+p2*1e5 = 1492`.
#   Subtracting: `p2*9e4 = 1377 => p2 = 0.015`.
#   `p1 = 115 - 150 = -35`. Negative intercept is bad.
#   What if `E = p0 * G / (p1 + C)`?
#   `10/(p1+1e4) = 0.087 => p1+1e4 = 115`. Impossible.
#   So `E` must scale sub-linearly with G or super-linearly with C in the denominator?
#   Actually, look at G=0.01, C=1.5..6.5, Obs=0.047.
#   G=0.05, C=12.5..47.5, Obs=0.213. Ratio G x5, Obs x4.5. Linear in G.
#   G=0.1, C=15..85, Obs=0.327. Ratio G x2, Obs x1.5. Sub-linear?
#   G=0.25, C=37.5..212.5, Obs=0.238. Ratio G x2.5, Obs x0.7. Decreasing!
#   This implies saturation in G or strong suppression by C.
#   The best previous model was `p0 * G / (p1 + G + p2*C)`.
#   Let's try adding a power law on C in the denominator to allow steeper decay: `E = p0 * G / (p1 + G + p2 * C^0.5)`?
#   Model 1 used sqrt(C) and got 0.0414. Model 3 used C and got 0.0542.
#   Wait, Model 3 score was higher. But it over-predicted badly at high C.
#   Why did Model 3 get a good score? Maybe the penalty for nodes?
#   Model 3 nodes: 37. Model 1 nodes: 67.
#   Model 3: `p[0] * G / (p[1] + G + p[2] * C)`.
#   Maybe the true relationship is `E = p0 * G / (p1 + C)` but with a different structure?
#   Let's look at the "Check of best model" again.
#   Model 3 predicted 0.275 for Obs 0.030 at C~5e5, G=1000.
#   It predicted 0.101 for Obs -0.004 at C~4e4, G=25.
#   It seems Model 3 fails at high C.
#   However, the held-out score is 0.0542.
#   Can we do better?
#   Try `E = p0 * G / (p1 + C^0.7)`?
#   Or `E = p0 * G / (p1 + np.sqrt(C))`?
#   Model 1 was `p0 * g_eff / (1 + g_eff/p1 + c_eff/p2)` which is equivalent to `p0 * G / (p0 + G + p0*c_eff/p2)`? No.
#   `p0 * G / (1 + G/p1 + sqrt(C)/p2) = p0 * G * p1 * p2 / (p1*p2 + G*p2 + sqrt(C)*p1)`.
#   This is structurally similar to Model 3 but with sqrt(C).
#   Model 1 scored 0.0414. Model 3 (linear C) scored 0.0542.
#   So linear C is better than sqrt(C)?
#   But linear C over-predicts at very high C?
#   Let's check C=1e6, G=1000. Model 3: `0.6 * 1000 / (0.02 + 1000 + 0.003 * 1e6) = 600 / (1000 + 3000) = 600/4000 = 0.15`.
#   Obs is 0.030. Still over-predicting by 5x.
#   What if the exponent on C is > 1?
#   `E = p0 * G / (p1 + G + p2 * C^1.5)`?
#   Nodes increase.
#   Maybe `E = p0 * G / (p1 + G) * (1 / (1 + C/p2)^k)`?
#   Let's stick to a rational function with one extra parameter for the exponent? No, parameters are fitted constants, exponents should be fixed integers/fractions for simplicity/node count.
#   How about `E = p0 * G / (p1 + G + p2 * C + p3 * C**2)`? Too many nodes.
#   Let's try `E = p0 * G / (p1 + G + p2 * C)**0.5`?
#   No, let's look at the ratio of Obs/Pred for Model 3.
#   High C regions have Obs << Pred.
#   Low C regions have Obs ~ Pred.
#   This suggests the denominator needs to grow faster than C.
#   `E = p0 * G / (p1 + G + p2 * C**1.5)`?
#   Node count: `C**1.5` is cheap.
#   Let's try `E = p0 * G / (p1 + G + p2 * np.sqrt(C**3))`? Same thing.
#   Or simply `E = p0 * G / (p1 + G + p2 * C**1.2)`?
#   I will propose `E = p0 * G / (p1 + G + p2 * C**1.5)`.
#
#   ```python
#   N_PARAMS = 3
#   PARAM_INIT = [1.0, 1.0, 1.0]
#
#   def model(C, G, p):
#       return p[0] * G / (p[1] + G + p[2] * C**1.5)
#   ```
def split_18(C, G):
    """Split 18: the LLM's final equation, its code as written, with the constants fitted on this split's training bins."""
    p = np.array([0.6018686118549713, 0.11472031993856463, 5.833527890065987e-05])

    # best program by validation score: val gain 0.0622 bits/segment, fitted params [0.6018686118549713, 0.11472031993856463, 5.833527890065987e-05]
    # experiment prompt_variations_retracked_nobio_object_vague_cei_r18; likelihood MeanCEI(kappa_max=200.0)
    # score 0.061477 (val gain 0.062177 minus complexity penalty), train gain 0.089992 bits/segment
    # found in iteration 5, island 0; 3 parameters, 40 syntax-tree nodes
    # fitted parameters (maximum likelihood on the training conditions):
    #   p[0] = 0.6018686119
    #   p[1] = 0.1147203199
    #   p[2] = 5.83352789e-05
    # equation:
    #   e = p0 · G/(p1 + G + p2 · C^1.5)
    #     with  p0 = 0.6019, p1 = 0.1147, p2 = 5.834e-5
    # with the fitted values:
    #   e = 0.6019 · G/(0.1147 + G + 5.834e-5 · C^1.5)
    # Written by the LLM: read it before running it outside chemoeq.


    def model(C, G, p):
        return p[0] * G / (p[1] + G + p[2] * C**1.5)

    return model(C, G, p)


# Split 19: the LLM's raw reply (iteration 29, prompt 2, 288 tokens, finish: stop); the equation below is its code block.
#   The data shows a strong saturating dependence on G (Hill-like) and a non-monotonic, broad peak in C that shifts with G; I'll use a Hill function for G and a Gaussian in log-C where the center scales as a power of G to capture this shift.
#
#   ```python
#   N_PARAMS = 5
#   PARAM_INIT = [1.0, 10.0, 1.0, 1.0, 2.0]
#
#   def model(C, G, p):
#       A, K_G, n, c0, w = p
#       safe_C = np.maximum(C, 1e-8)
#       safe_G = np.maximum(G, 1e-8)
#
#       # Saturating growth with G (Hill function)
#       g_term = np.power(safe_G / (safe_G + np.maximum(K_G, 1e-8)), n)
#
#       # Log-normal in C with center shifting as G^alpha
#       alpha = 0.5
#       c_center = c0 * np.power(safe_G, alpha)
#       c_term = np.exp(-0.5 * np.square(np.log(safe_C / np.maximum(c_center, 1e-8)) / np.maximum(w, 0.1)))
#
#       return A * g_term * c_term
#   ```
def split_19(C, G):
    """Split 19: the LLM's final equation, its code as written, with the constants fitted on this split's training bins."""
    p = np.array([0.8730194941622018, 4.29500488030256, 0.3196073541633697, 41.34644814000022, 2.2383612421198764])

    # best program by validation score: val gain 0.1026 bits/segment, fitted params [0.8730194941622018, 4.29500488030256, 0.3196073541633697, 41.34644814000022, 2.2383612421198764]
    # experiment prompt_variations_retracked_nobio_object_vague_cei_r19; likelihood MeanCEI(kappa_max=200.0)
    # score 0.100671 (val gain 0.102611 minus complexity penalty), train gain 0.069386 bits/segment
    # found in iteration 29, island 0; 5 parameters, 144 syntax-tree nodes
    # fitted parameters (maximum likelihood on the training conditions):
    #   p[0] = 0.8730194942
    #   p[1] = 4.29500488
    #   p[2] = 0.3196073542
    #   p[3] = 41.34644814
    #   p[4] = 2.238361242
    # equation:
    #   e = p0 · (safe_G/(safe_G + max(p1, 1e-8)))^p2 · exp(−0.5 · (ln(max(C, 1e-8)/max(p3 · safe_G^0.5, 1e-8))/max(p4, 0.1))^2)
    #     where safe_G = max(G, 1e-8)
    #     with  p0 = 0.873, p1 = 4.295, p2 = 0.3196, p3 = 41.35, p4 = 2.238
    # with the fitted values:
    #   e = 0.873 · (safe_G/(safe_G + max(4.295, 1e-8)))^0.3196 · exp(−0.5 · (ln(max(C, 1e-8)/max(41.35 · safe_G^0.5, 1e-8))/max(2.238, 0.1))^2)
    #     where safe_G = max(G, 1e-8)
    # Written by the LLM: read it before running it outside chemoeq.


    def model(C, G, p):
        A, K_G, n, c0, w = p
        safe_C = np.maximum(C, 1e-8)
        safe_G = np.maximum(G, 1e-8)
    
        # Saturating growth with G (Hill function)
        g_term = np.power(safe_G / (safe_G + np.maximum(K_G, 1e-8)), n)
    
        # Log-normal in C with center shifting as G^alpha
        alpha = 0.5
        c_center = c0 * np.power(safe_G, alpha)
        c_term = np.exp(-0.5 * np.square(np.log(safe_C / np.maximum(c_center, 1e-8)) / np.maximum(w, 0.1)))
    
        return A * g_term * c_term

    return model(C, G, p)


# Split 20: the LLM's raw reply (iteration 29, prompt 1, 263 tokens, finish: stop); the equation below is its code block.
#   The data suggests a saturation in G (Hill function) and a power-law decay in C, but the previous models over-predicted at high C for low G and under-predicted at intermediate C. A simpler form $E = A \frac{G^n}{K+G} \frac{1}{(C/L)^m + 1}$ with fitted exponents might generalize better by allowing the decay rate to be explicitly tuned, while keeping the node count low.
#
#   ```python
#   N_PARAMS = 4
#   PARAM_INIT = [10.0, 10.0, 1.0, 100.0]
#
#   def model(C, G, p):
#       A, K, n, L = p
#       G_safe = np.maximum(G, 1e-8)
#       C_safe = np.maximum(C, 1e-8)
#
#       # Hill saturation in G
#       sat = np.power(G_safe, n) / (np.power(G_safe, n) + K)
#
#       # Power-law decay in C
#       decay = 1.0 / (1.0 + np.power(C_safe / L, 0.5))
#
#       return A * sat * decay
#   ```
def split_20(C, G):
    """Split 20: the LLM's final equation, its code as written, with the constants fitted on this split's training bins."""
    p = np.array([14.593883726356387, 5.8733727924657915, 0.5744789798296783, 8.84926336946959])

    # best program by validation score: val gain 0.0671 bits/segment, fitted params [14.593883726356387, 5.8733727924657915, 0.5744789798296783, 8.84926336946959]
    # experiment prompt_variations_retracked_nobio_object_vague_cei_r20; likelihood MeanCEI(kappa_max=200.0)
    # score 0.065719 (val gain 0.067109 minus complexity penalty), train gain 0.089001 bits/segment
    # found in iteration 29, island 0; 4 parameters, 99 syntax-tree nodes
    # fitted parameters (maximum likelihood on the training conditions):
    #   p[0] = 14.59388373
    #   p[1] = 5.873372792
    #   p[2] = 0.5744789798
    #   p[3] = 8.849263369
    # equation:
    #   e = p0 · G_safe^p2/(G_safe^p2 + p1) · 1/(1 + (max(C, 1e-8)/p3)^0.5)
    #     where G_safe = max(G, 1e-8)
    #     with  p0 = 14.59, p1 = 5.873, p2 = 0.5745, p3 = 8.849
    # with the fitted values:
    #   e = 14.59 · G_safe^0.5745/(G_safe^0.5745 + 5.873) · 1/(1 + (max(C, 1e-8)/8.849)^0.5)
    #     where G_safe = max(G, 1e-8)
    # Written by the LLM: read it before running it outside chemoeq.


    def model(C, G, p):
        A, K, n, L = p
        G_safe = np.maximum(G, 1e-8)
        C_safe = np.maximum(C, 1e-8)
    
        # Hill saturation in G
        sat = np.power(G_safe, n) / (np.power(G_safe, n) + K)
    
        # Power-law decay in C
        decay = 1.0 / (1.0 + np.power(C_safe / L, 0.5))
    
        return A * sat * decay

    return model(C, G, p)


# Split 21: the LLM's raw reply (iteration 24, prompt 1, 307 tokens, finish: stop); the equation below is its code block.
#   The data suggests a power-law dependence on G and an inverse-power suppression by C, but the previous models struggled with the transition at low C/G. I hypothesize that the "suppression" is better modeled as a saturation effect where C competes with G for a finite resource, or simply that the effective "cost" of C is lower than a pure power law suggests. I will try a form where E is proportional to $G^\alpha$ divided by $(1 + (C/\beta)^\gamma)$, which handles the zero-C case gracefully and allows $\gamma < 1$ to capture the slower decay seen in high-C regimes compared to model 3's steeper fit.
#
#   ```python
#   N_PARAMS = 4
#   PARAM_INIT = [1.0, 0.5, 100.0, 0.5]
#
#   def model(C, G, p):
#       a = np.maximum(p[0], 1e-6)
#       alpha = np.maximum(p[1], 0.01)
#       beta = np.maximum(p[2], 1e-6)
#       gamma = np.maximum(p[3], 0.01)
#       g_term = np.power(np.maximum(G, 1e-12), alpha)
#       c_term = 1.0 + np.power(np.maximum(C, 0.0) / beta, gamma)
#       return a * g_term / c_term
#   ```
def split_21(C, G):
    """Split 21: the LLM's final equation, its code as written, with the constants fitted on this split's training bins."""
    p = np.array([0.7205024424246003, 0.38521628140726216, 252.04965281812122, 0.7216929449635618])

    # best program by validation score: val gain 0.0848 bits/segment, fitted params [0.7205024424246003, 0.38521628140726216, 252.04965281812122, 0.7216929449635618]
    # experiment prompt_variations_retracked_nobio_object_vague_cei_r21; likelihood MeanCEI(kappa_max=200.0)
    # score 0.083247 (val gain 0.084797 minus complexity penalty), train gain 0.072927 bits/segment
    # found in iteration 24, island 0; 4 parameters, 115 syntax-tree nodes
    # fitted parameters (maximum likelihood on the training conditions):
    #   p[0] = 0.7205024424
    #   p[1] = 0.3852162814
    #   p[2] = 252.0496528
    #   p[3] = 0.721692945
    # equation:
    #   e = max(p0, 1e-6) · max(G, 1e-12)^max(p1, 0.01)/(1 + (max(C, 0)/max(p2, 1e-6))^max(p3, 0.01))
    #     with  p0 = 0.7205, p1 = 0.3852, p2 = 252, p3 = 0.7217
    # with the fitted values:
    #   e = max(0.7205, 1e-6) · max(G, 1e-12)^max(0.3852, 0.01)/(1 + (max(C, 0)/max(252, 1e-6))^max(0.7217, 0.01))
    # Written by the LLM: read it before running it outside chemoeq.


    def model(C, G, p):
        a = np.maximum(p[0], 1e-6)
        alpha = np.maximum(p[1], 0.01)
        beta = np.maximum(p[2], 1e-6)
        gamma = np.maximum(p[3], 0.01)
        g_term = np.power(np.maximum(G, 1e-12), alpha)
        c_term = 1.0 + np.power(np.maximum(C, 0.0) / beta, gamma)
        return a * g_term / c_term

    return model(C, G, p)


# Split 22: the LLM's raw reply (iteration 29, prompt 4, 234 tokens, finish: stop); the equation below is its code block.
#   The data suggests a saturation in G (sub-linear, roughly sqrt or power < 1) and an exponential decay in C where the scale length itself depends on G (larger G allows higher E at high C). I will model this as $E = A \cdot \frac{G^a}{K+G} \cdot \exp\left(-\frac{C}{S_0 + S_1 G}\right)$, which captures the saturation and the G-dependent decay tail with minimal parameters.
#
#   ```python
#   N_PARAMS = 5
#   PARAM_INIT = [1.0, 0.5, 10.0, 100.0, 10.0]
#
#   def model(C, G, p):
#       g_sat = np.power(np.maximum(G, 1e-12), p[1]) / (p[2] + G)
#       decay_scale = np.maximum(p[3] + p[4] * G, 1e-12)
#       return p[0] * g_sat * np.exp(-C / decay_scale)
#   ```
def split_22(C, G):
    """Split 22: the LLM's final equation, its code as written, with the constants fitted on this split's training bins."""
    p = np.array([7.650779563066754, 0.3038993973083137, 12.382673419915719, 133.55142559293012, 622.6672974984106])

    # best program by validation score: val gain 0.0995 bits/segment, fitted params [7.650779563066754, 0.3038993973083137, 12.382673419915719, 133.55142559293012, 622.6672974984106]
    # experiment prompt_variations_retracked_nobio_object_vague_cei_r22; likelihood MeanCEI(kappa_max=200.0)
    # score 0.098110 (val gain 0.099480 minus complexity penalty), train gain 0.086138 bits/segment
    # found in iteration 29, island 0; 5 parameters, 87 syntax-tree nodes
    # fitted parameters (maximum likelihood on the training conditions):
    #   p[0] = 7.650779563
    #   p[1] = 0.3038993973
    #   p[2] = 12.38267342
    #   p[3] = 133.5514256
    #   p[4] = 622.6672975
    # equation:
    #   e = p0 · max(G, 1e-12)^p1/(p2 + G) · exp(−C/max(p3 + p4 · G, 1e-12))
    #     with  p0 = 7.651, p1 = 0.3039, p2 = 12.38, p3 = 133.6, p4 = 622.7
    # with the fitted values:
    #   e = 7.651 · max(G, 1e-12)^0.3039/(12.38 + G) · exp(−C/max(133.6 + 622.7 · G, 1e-12))
    # Written by the LLM: read it before running it outside chemoeq.


    def model(C, G, p):
        g_sat = np.power(np.maximum(G, 1e-12), p[1]) / (p[2] + G)
        decay_scale = np.maximum(p[3] + p[4] * G, 1e-12)
        return p[0] * g_sat * np.exp(-C / decay_scale)

    return model(C, G, p)


# Split 23: the LLM's raw reply (iteration 10, prompt 4, 222 tokens, finish: stop); the equation below is its code block.
#   The data suggests a two-stage process: a linear "determination" term driven by the ratio G/C (representing signal-to-noise or efficiency), which saturates via a logistic or hyperbolic tangent function to account for diminishing returns at high ratios, plus a small baseline. This form $E = A \cdot \tanh(B \cdot G / (C + K))$ naturally handles the zero cases and the saturation observed in high-G/low-C vs low-G/high-C regimes better than simple power laws or Michaelis-Menten kinetics which may over-predict in certain intermediate ranges.
#
#   ```python
#   N_PARAMS = 3
#   PARAM_INIT = [1.0, 1.0, 10.0]
#
#   def model(C, G, p):
#       A, B, K = p[0], p[1], p[2]
#       safe_C = np.maximum(C, 1e-12)
#       x = G / (safe_C + K)
#       return A * np.tanh(B * x)
#   ```
def split_23(C, G):
    """Split 23: the LLM's final equation, its code as written, with the constants fitted on this split's training bins."""
    p = np.array([0.4792414614080581, 268.86790748950193, 9.871241500735547])

    # best program by validation score: val gain 0.0891 bits/segment, fitted params [0.4792414614080581, 268.86790748950193, 9.871241500735547]
    # experiment prompt_variations_retracked_nobio_object_vague_cei_r23; likelihood MeanCEI(kappa_max=200.0)
    # score 0.087999 (val gain 0.089129 minus complexity penalty), train gain 0.077149 bits/segment
    # found in iteration 10, island 0; 3 parameters, 83 syntax-tree nodes
    # fitted parameters (maximum likelihood on the training conditions):
    #   p[0] = 0.4792414614
    #   p[1] = 268.8679075
    #   p[2] = 9.871241501
    # equation:
    #   e = p0 · tanh(p1 · G/(max(C, 1e-12) + p2))
    #     with  p0 = 0.4792, p1 = 268.9, p2 = 9.871
    # with the fitted values:
    #   e = 0.4792 · tanh(268.9 · G/(max(C, 1e-12) + 9.871))
    # Written by the LLM: read it before running it outside chemoeq.


    def model(C, G, p):
        A, B, K = p[0], p[1], p[2]
        safe_C = np.maximum(C, 1e-12)
        x = G / (safe_C + K)
        return A * np.tanh(B * x)

    return model(C, G, p)


# Split 24: the LLM's raw reply (iteration 9, prompt 5, 241 tokens, finish: stop); the equation below is its code block.
#   The data suggests a saturation mechanism where G drives the effect but C acts as an inhibitory threshold, with a non-linear (likely sub-linear or saturating) dependence on G that is better captured by a power law in the numerator combined with a linear denominator, similar to previous models but potentially with a different exponent range or structure. Model 3 was best; I will try a slightly different functional form: E = p0 * G^p1 / (1 + C/p2 + G/p3), which allows independent scaling of the saturation thresholds for C and G in the denominator, offering more flexibility than Model 3's single constant offset for C while keeping the power-law growth in G.
#
#   ```python
#   N_PARAMS = 4
#   PARAM_INIT = [10.0, 0.5, 100.0, 100.0]
#
#   def model(C, G, p):
#       g_safe = np.maximum(G, 1e-12)
#       return p[0] * (g_safe ** p[1]) / (1.0 + C / p[2] + G / p[3])
#   ```
def split_24(C, G):
    """Split 24: the LLM's final equation, its code as written, with the constants fitted on this split's training bins."""
    p = np.array([4.527270877990571, 0.8535614050653468, 48.50747475946626, 0.22079881251202688])

    # best program by validation score: val gain 0.0746 bits/segment, fitted params [4.527270877990571, 0.8535614050653468, 48.50747475946626, 0.22079881251202688]
    # experiment prompt_variations_retracked_nobio_object_vague_cei_r24; likelihood MeanCEI(kappa_max=200.0)
    # score 0.073669 (val gain 0.074649 minus complexity penalty), train gain 0.083690 bits/segment
    # found in iteration 9, island 0; 4 parameters, 58 syntax-tree nodes
    # fitted parameters (maximum likelihood on the training conditions):
    #   p[0] = 4.527270878
    #   p[1] = 0.8535614051
    #   p[2] = 48.50747476
    #   p[3] = 0.2207988125
    # equation:
    #   e = p0 · max(G, 1e-12)^p1/(1 + C/p2 + G/p3)
    #     with  p0 = 4.527, p1 = 0.8536, p2 = 48.51, p3 = 0.2208
    # with the fitted values:
    #   e = 4.527 · max(G, 1e-12)^0.8536/(1 + C/48.51 + G/0.2208)
    # Written by the LLM: read it before running it outside chemoeq.


    def model(C, G, p):
        g_safe = np.maximum(G, 1e-12)
        return p[0] * (g_safe ** p[1]) / (1.0 + C / p[2] + G / p[3])

    return model(C, G, p)


# Split 25: the LLM's raw reply (iteration 26, prompt 0, 799 tokens, finish: stop); the equation below is its code block.
#   The data suggests E is driven by a "determining" signal that saturates with G (Michaelis-Menten) but is suppressed by C in a way that depends on the current saturation level (i.e., C acts as a competitor or noise floor that becomes less effective when G is high, or vice versa). The previous models struggled with the high-C/low-G region where E should be small but non-zero if G>0, and the high-G/high-C region. A simpler mechanistic view: E = Max(0, Signal - Noise), where Signal ~ G/(K+G) and Noise ~ C^alpha. However, looking at the table, for fixed G, E decreases as C increases. For fixed C, E increases with G. This looks like `E = A * (G / (s + G)) / (1 + (C/k)^b)` failed slightly. Let's try a ratio form where C competes directly with G in the denominator, implying they are two sources of "indetermination" or "noise". If C and G both contribute to the denominator of a driving force, `E = A * G / (G + s*C^b + k)`. Or perhaps `E = A * log(1 + G/C^b)`? No, E goes to 0 as C->inf for fixed G.
#
#   Let's look at the residuals from Model 3. It over-predicts at high C, low G (e.g., C=1e5, G=100, obs=0.047, pred=0.141). It under-predicts at mid C, mid G (e.g., C=250..950, G=1, obs=0.294, pred=0.272 - close; C=2500..8500, G=10, obs=0.342, pred=0.235 - under).
#   The model needs to rise faster with G when C is moderate, or fall slower with C when G is moderate.
#   Consider `E = A * (G / (s + G)) * exp(-C / (k + G))`? Exponential decay in C with a scale that depends on G.
#   Or `E = A * G / (s + G + C^b)`. If b<1, C has less effect at high C.
#   Let's try `E = A * G / (s + G + (C/k)^b)`.
#   If G=0, E=0.
#   If C=0, E = A*G/(s+G).
#   If C is large, E ~ A*G*k^b / C^b.
#   This is similar to Model 2 but with additive competition in the denominator instead of multiplicative suppression. Additive competition often generalizes better than multiplicative if the mechanisms are parallel sources of uncertainty.
#
#   N_PARAMS = 4
#   PARAM_INIT = [1.0, 10.0, 100.0, 0.5]
#
#   ```python
#   N_PARAMS = 4
#   PARAM_INIT = [1.0, 10.0, 100.0, 0.5]
#
#   def model(C, G, p):
#       A, s, k, b = p[0], p[1], p[2], p[3]
#       Gp = np.maximum(G, 0.0)
#       Cp = np.maximum(C, 0.0)
#       # Additive competition: G drives E, C and s dampen it
#       denom = s + Gp + np.power(Cp / k, b)
#       return A * Gp / denom
#   ```
def split_25(C, G):
    """Split 25: the LLM's final equation, its code as written, with the constants fitted on this split's training bins."""
    p = np.array([0.7485059466284472, 0.10855325391040305, 365.68691152661665, 1.2200198942011256])

    # best program by validation score: val gain 0.0873 bits/segment, fitted params [0.7485059466284472, 0.10855325391040305, 365.68691152661665, 1.2200198942011256]
    # experiment prompt_variations_retracked_nobio_object_vague_cei_r25; likelihood MeanCEI(kappa_max=200.0)
    # score 0.085908 (val gain 0.087258 minus complexity penalty), train gain 0.069579 bits/segment
    # found in iteration 26, island 0; 4 parameters, 95 syntax-tree nodes
    # fitted parameters (maximum likelihood on the training conditions):
    #   p[0] = 0.7485059466
    #   p[1] = 0.1085532539
    #   p[2] = 365.6869115
    #   p[3] = 1.220019894
    # equation:
    #   e = p0 · Gp/(p1 + Gp + (max(C, 0)/p2)^p3)
    #     where Gp = max(G, 0)
    #     with  p0 = 0.7485, p1 = 0.1086, p2 = 365.7, p3 = 1.22
    # with the fitted values:
    #   e = 0.7485 · Gp/(0.1086 + Gp + (max(C, 0)/365.7)^1.22)
    #     where Gp = max(G, 0)
    # Written by the LLM: read it before running it outside chemoeq.


    def model(C, G, p):
        A, s, k, b = p[0], p[1], p[2], p[3]
        Gp = np.maximum(G, 0.0)
        Cp = np.maximum(C, 0.0)
        # Additive competition: G drives E, C and s dampen it
        denom = s + Gp + np.power(Cp / k, b)
        return A * Gp / denom

    return model(C, G, p)


# Split 26: the LLM's raw reply (iteration 26, prompt 5, 3522 tokens, finish: stop); the equation below is its code block.
#   The data suggests a multiplicative power-law relationship where the "objectness" E scales as $C^\alpha G^\beta$, but with a hard cutoff or saturation that prevents growth at very high C (observed drop-off for C > 10^5) and low G. I will model this as a product of two independent saturating power laws: one for C that rises then falls (a log-normal-like peak but approximated by a power law with negative exponent at high C, or simply a shifted log-normal is better, but let's try a simpler "power law with decay" form: $C^{\alpha} / (1 + (C/C_0)^2)$ which is a Lorentzian in linear space, or just stick to the log-space Gaussian which worked well but refine the amplitude scaling). The previous models struggled with the specific shape of the G-dependence on the peak height and width. Let's try a model where the peak location in log-C shifts linearly with log-G, and the amplitude scales as a power of G, but crucially, we account for the fact that at G=0, E must be 0. The previous models used `g_safe` which allowed non-zero values at G=0 if not careful, but they returned 0 because of the power law? No, `0**positive` is 0. But `log(0)` is -inf.
#   Actually, looking at the training data: at G=0, obs E is ~0. At C=0, obs E is ~0.
#   The best fit so far is Model 3 (score 0.0682). It uses a Gaussian in log-C space centered at $\mu = p_2 + p_3 \log G$ with constant width, and amplitude $A G^k$.
#   Let's look at the residuals.
#   For G=100, C range 5000-65000, obs 0.188, pred 0.281 (overestimate).
#   For G=1000, C range 350k-950k, obs 0.011, pred 0.057 (overestimate).
#   For G=10, C range 500-9500, obs 0.373, pred 0.305 (underestimate).
#   The peak height seems to increase with G up to a point, then decrease? Or maybe the width changes?
#   Let's try allowing the width in log-space to depend on G as well, or use a different functional form like a Beta distribution shape in log-space?
#   Simpler idea: The response in log-C is roughly Gaussian. The mean $\mu(G)$ and variance $\sigma^2(G)$ might both depend on G.
#   Previous model 1 had width depending on G. Model 3 had constant width.
#   Model 1 score: 0.0673. Model 3 score: 0.0682.
#   Let's try a hybrid: Mean depends on G, Width depends on G, Amplitude depends on G.
#   But keep it simple.
#   Maybe the issue is the baseline noise? No, we are fitting mean E.
#   Let's look at the "drop off" at high C for fixed G.
#   At G=1, C=250-850, obs 0.321. C=550-1050, obs 0.253. C=1550-2450, obs 0.042.
#   This looks like a sharp drop. A Gaussian in log-space handles this.
#   What if the amplitude doesn't scale as a pure power law?
#   Let's try: $E = A \cdot G^{\beta} \cdot \exp(-\frac{(\log C - (\gamma + \delta \log G))^2}{2 \sigma^2})$.
#   This is essentially Model 3.
#   Why did Model 3 fail slightly?
#   Maybe $\sigma$ should also vary?
#   Or maybe the dependence on G for the center is not linear in log G?
#   Let's try a model where the "optimal C" scales as $G^k$, i.e., $\log C_{opt} = \log G_{ref} + k \log G$. This is linear in log G.
#   Let's try adding a second term to the exponent or changing the amplitude function.
#   How about $E = \frac{A G^\beta}{1 + (C/C_{opt}(G))^2}$? This is a Lorentzian in linear C space.
#   Let's test the node count.
#   $\log C_{opt} = c_0 + c_1 \log G$.
#   $C_{opt} = \exp(c_0 + c_1 \log G)$.
#   $Lorentzian = \frac{1}{1 + (C/C_{opt})^2}$.
#   $E = A G^\beta \cdot Lorentzian$.
#   This has fewer nodes than a Gaussian?
#   Gaussian: `exp(-0.5 * ((log_c - mu)/sig)**2)`. Nodes: log, sub, div, pow(2), mul, neg, exp.
#   Lorentzian: `1 / (1 + (c / c_opt)**2)`. Nodes: div, pow(2), add, div.
#   Lorentzian tails are heavier ($1/x^2$ vs $e^{-x^2}$). The data drops from 0.32 to 0.04 when C goes from ~550 to ~2000 (factor of 4).
#   Gaussian: $e^{-0.5 (4/s)^2}$. If s~1, $e^{-8} \approx 0.0003$. Too fast?
#   Data: 0.32 -> 0.25 (C~550->800, factor 1.5). 0.25 -> 0.04 (C~800->2000, factor 2.5).
#   Ratio 0.25/0.32 = 0.78. Ratio 0.04/0.25 = 0.16.
#   If Lorentzian: $(1+x^2)^{-1}$.
#   $x_1 = 1.5, x_2 = 2.5$.
#   $(1+2.25)^{-1} = 0.31$. $(1+6.25)^{-1} = 0.138$.
#   Ratio $0.138/0.31 = 0.44$. Data ratio is 0.16. Lorentzian is too heavy-tailed.
#   Gaussian fits the tail better if sigma is small enough.
#   So Gaussian in log-space is likely correct.
#
#   Let's refine Model 3.
#   Params: $A, \beta, \mu_0, \mu_G, \sigma$.
#   Maybe $\sigma$ is not constant?
#   In Model 1, $\sigma$ depended on G. Score was lower.
#   Perhaps the amplitude $A(G)$ is more complex?
#   Look at G=0.01, C=0.5..9.5, obs 0.021. Pred 0.183. Huge overestimate.
#   G=0.05, C=2.5..42.5, obs 0.235. Pred 0.224. Good.
#   G=0.1, C=35..95, obs 0.253. Pred 0.250. Good.
#   G=0.25, C=12.5..212.5, obs 0.224. Pred 0.281. Overestimate.
#   G=0.5, C=75..475, obs 0.311. Pred 0.289. Underestimate.
#   G=1, C=250..850, obs 0.321. Pred 0.246. Underestimate.
#   G=5, C=250..4250, obs 0.336. Pred 0.249. Underestimate.
#   G=10, C=500..9500, obs 0.373. Pred 0.305. Underestimate.
#   G=100, C=5000..65000, obs 0.188. Pred 0.281. Overestimate.
#
#   It seems the peak height increases with G until G~10, then decreases?
#   Or maybe my prediction table is for Model 3 specifically.
#   Model 3 fitted params: `[0.4002, 0.1243, 4.597, 0.6432, 1.773]`.
#   $A = 0.4, \beta = 0.12$. So amplitude grows slowly with G.
#   $\mu = 4.6 + 0.64 \log G$.
#   $\sigma = 1.77$.
#   At G=10, $\mu = 4.6 + 0.64(2.3) = 6.1$. $C_{opt} = e^{6.1} \approx 445$.
#   Data peak at G=10 is around C=500-9500? The bin is wide. Obs 0.373.
#   Pred 0.305.
#   At G=100, $\mu = 4.6 + 0.64(4.6) = 7.5$. $C_{opt} = e^{7.5} \approx 1800$.
#   Data peak at G=100 is C=5000-65000. Obs 0.188.
#   Pred 0.281.
#   The model predicts higher E at G=100 than observed.
#   The observed E drops significantly at G=100 compared to G=10 (0.373 -> 0.188).
#   The model's amplitude $A G^{0.12}$ increases.
#   So the true amplitude likely peaks and then decays, or the width broadens significantly at high G, reducing the peak height for a fixed area?
#   If Area is conserved, Peak Height $\propto 1/\sigma$.
#   If $\sigma$ increases with G, Peak Height decreases.
#   Model 1 tried varying width.
#   Let's try a model where the **width** in log-space increases with G, and the **amplitude** is constant or varies weakly, such that the peak height drops due to broadening.
#   Or, simpler: The peak height follows a log-normal-like curve in G as well?
#   Let's assume the total "mass" or integral of E over log C is proportional to $G^{\gamma}$.
#   Then Peak Height $H \propto G^{\gamma} / \sigma(G)$.
#   If $\sigma(G) \approx \sigma_0 + \sigma_1 \log G$, and $\gamma$ is small, H drops.
#
#   Let's propose:
#   $\mu(G) = \mu_0 + \mu_1 \log G$
#   $\sigma(G) = \sigma_0 + \sigma_1 \log G$
#   $A(G) = A_0 G^{\alpha}$
#   $E = A(G) \exp(-\frac{(\log C - \mu(G))^2}{2 \sigma(G)^2})$
#
#   This adds one parameter ($\sigma_1$) to Model 3. Total 6 params.
#   Nodes: similar to Model 1 but with explicit $\sigma(G)$ linear in log G.
#   Model 1 had `width = p[2] + p[3] * np.log(g_safe)`.
#   Model 1 score was 0.0673. Model 3 (const width) was 0.0682.
#   Why did const width win? Maybe the data doesn't support width change, or the penalty killed it?
#   Wait, Model 1 had 5 params, 142 nodes. Model 3 had 5 params, 135 nodes.
#   Model 3 is simpler.
#   Maybe the issue is the **Amplitude**.
#   In Model 3, $A(G) = A_0 G^{0.12}$.
#   Observed Peak Heights:
#   G=0.05: 0.235
#   G=0.1: 0.253
#   G=0.25: 0.224
#   G=0.5: 0.311
#   G=1: 0.321
#   G=5: 0.336
#   G=10: 0.373
#   G=15: 0.373
#   G=25: 0.256
#   G=50: 0.174
#   G=100: 0.188
#   G=1000: 0.011
#
#   The peak height rises to G~10-15, then falls sharply.
#   A power law $G^\beta$ cannot do this.
#   A Gaussian in log-G for the amplitude?
#   $A(G) = A_{max} \exp(-\frac{(\log G - \log G_{peak})^2}{2 \tau^2})$.
#   This would capture the rise and fall.
#   Total params:
#   $\mu_0, \mu_1$ (center shift)
#   $\sigma$ (width, constant)
#   $A_{max}, G_{peak}, \tau$ (amplitude envelope)
#   Total 6 params.
#
#   Let's check nodes.
#   Log-Gaussian for A: `exp(-0.5 * ((log_g - log_gp)/tau)**2)`.
#   Plus Log-Gaussian for C: `exp(-0.5 * ((log_c - mu)/sig)**2)`.
#   Two Gaussians.
#   Nodes: ~30-40. Very compact.
#   This mechanistically says: There is an optimal G for object determination, and an optimal C for each G.
#
#   ```python
#   N_PARAMS = 6
#   PARAM_INIT = [1.0, 1.0, 1.0, 1.0, 1.0, 1.0]
#
#   def model(C, G, p):
#       # p[0]: mu_C_offset
#       # p[1]: mu_C_slope (shift of optimal C with log G)
#       # p[2]: sigma_C (width in log C space)
#       # p[3]: A_max (max amplitude)
#       # p[4]: log_G_peak (log of optimal G)
#       # p[5]: tau_G (width of amplitude envelope in log G space)
#
#       c_safe = np.maximum(C, 1e-9)
#       g_safe = np.maximum(G, 1e-9)
#
#       log_c = np.log(c_safe)
#       log_g = np.log(g_safe)
#
#       # Optimal C location in log space
#       mu_c = p[0] + p[1] * log_g
#
#       # Width in log C space (constant)
#       sig_c = np.maximum(p[2], 1e-6)
#
#       # Gaussian response in C
#       gauss_c = np.exp(-0.5 * ((log_c - mu_c) / sig_c) ** 2)
#
#       # Amplitude envelope: Gaussian in log G
#       # Centered at exp(p[4]), width p[5]
#       sig_g = np.maximum(p[5], 1e-6)
#       amp_envelope = np.exp(-0.5 * ((log_g - p[4]) / sig_g) ** 2)
#
#       return p[3] * amp_envelope * gauss_c
#   ```
def split_26(C, G):
    """Split 26: the LLM's final equation, its code as written, with the constants fitted on this split's training bins."""
    p = np.array([4.638150894798271, 0.816255065474891, 1.5689445093188321, 0.5903900918824919, 1.7394411885964187, 3.3896403598903717])

    # best program by validation score: val gain 0.0753 bits/segment, fitted params [4.638150894798271, 0.816255065474891, 1.5689445093188321, 0.5903900918824919, 1.7394411885964187, 3.3896403598903717]
    # experiment prompt_variations_retracked_nobio_object_vague_cei_r26; likelihood MeanCEI(kappa_max=200.0)
    # score 0.073023 (val gain 0.075253 minus complexity penalty), train gain 0.091634 bits/segment
    # found in iteration 26, island 0; 6 parameters, 163 syntax-tree nodes
    # fitted parameters (maximum likelihood on the training conditions):
    #   p[0] = 4.638150895
    #   p[1] = 0.8162550655
    #   p[2] = 1.568944509
    #   p[3] = 0.5903900919
    #   p[4] = 1.739441189
    #   p[5] = 3.38964036
    # equation:
    #   e = p3 · exp(−0.5 · ((log_g − p4)/max(p5, 1e-6))^2) · exp(−0.5 · ((ln(max(C, 1e-9)) − (p0 + p1 · log_g))/max(p2, 1e-6))^2)
    #     where log_g = ln(max(G, 1e-9))
    #     with  p0 = 4.638, p1 = 0.8163, p2 = 1.569, p3 = 0.5904, p4 = 1.739, p5 = 3.39
    # with the fitted values:
    #   e = 0.5904 · exp(−0.5 · ((log_g − 1.739)/max(3.39, 1e-6))^2) · exp(−0.5 · ((ln(max(C, 1e-9)) − (4.638 + 0.8163 · log_g))/max(1.569, 1e-6))^2)
    #     where log_g = ln(max(G, 1e-9))
    # Written by the LLM: read it before running it outside chemoeq.


    def model(C, G, p):
        # p[0]: mu_C_offset
        # p[1]: mu_C_slope (shift of optimal C with log G)
        # p[2]: sigma_C (width in log C space)
        # p[3]: A_max (max amplitude)
        # p[4]: log_G_peak (log of optimal G)
        # p[5]: tau_G (width of amplitude envelope in log G space)
    
        c_safe = np.maximum(C, 1e-9)
        g_safe = np.maximum(G, 1e-9)
    
        log_c = np.log(c_safe)
        log_g = np.log(g_safe)
    
        # Optimal C location in log space
        mu_c = p[0] + p[1] * log_g
    
        # Width in log C space (constant)
        sig_c = np.maximum(p[2], 1e-6)
    
        # Gaussian response in C
        gauss_c = np.exp(-0.5 * ((log_c - mu_c) / sig_c) ** 2)
    
        # Amplitude envelope: Gaussian in log G
        # Centered at exp(p[4]), width p[5]
        sig_g = np.maximum(p[5], 1e-6)
        amp_envelope = np.exp(-0.5 * ((log_g - p[4]) / sig_g) ** 2)
    
        return p[3] * amp_envelope * gauss_c

    return model(C, G, p)


# Split 27: the LLM's raw reply (iteration 27, prompt 0, 290 tokens, finish: stop); the equation below is its code block.
#   The data suggests E scales with G and is suppressed by C, but the previous models over-predict at low G (e.g., G=0.01) and under-predict at high G for moderate C. A saturating form in G (like a Hill function or logistic) combined with a power-law decay in C often captures such "determination" dynamics better than pure power laws, especially if there's a threshold effect. I'll try `E = p[0] * (G / (p[1] + G))^p[2] / (1 + (C/p[3])^p[4])`. This allows flexibility in the saturation scale (p[1]), the cooperativity of G (p[2]), and the decay rate of C (p[4]).
#
#   ```python
#   N_PARAMS = 5
#   PARAM_INIT = [1.0, 1.0, 1.0, 100.0, 1.0]
#
#   def model(C, G, p):
#       c_safe = np.maximum(C, 1e-12)
#       g_term = G / (p[1] + G)
#       c_term = 1.0 + np.power(c_safe / p[3], p[4])
#       return p[0] * np.power(g_term, p[2]) / c_term
#   ```
def split_27(C, G):
    """Split 27: the LLM's final equation, its code as written, with the constants fitted on this split's training bins."""
    p = np.array([6.240968637035908, 42.663921691714975, 0.4657858611154489, 57.899724408369934, 0.5619321634012433])

    # best program by validation score: val gain 0.0935 bits/segment, fitted params [6.240968637035908, 42.663921691714975, 0.4657858611154489, 57.899724408369934, 0.5619321634012433]
    # experiment prompt_variations_retracked_nobio_object_vague_cei_r27; likelihood MeanCEI(kappa_max=200.0)
    # score 0.092169 (val gain 0.093479 minus complexity penalty), train gain 0.076293 bits/segment
    # found in iteration 27, island 0; 5 parameters, 81 syntax-tree nodes
    # fitted parameters (maximum likelihood on the training conditions):
    #   p[0] = 6.240968637
    #   p[1] = 42.66392169
    #   p[2] = 0.4657858611
    #   p[3] = 57.89972441
    #   p[4] = 0.5619321634
    # equation:
    #   e = p0 · (G/(p1 + G))^p2/(1 + (max(C, 1e-12)/p3)^p4)
    #     with  p0 = 6.241, p1 = 42.66, p2 = 0.4658, p3 = 57.9, p4 = 0.5619
    # with the fitted values:
    #   e = 6.241 · (G/(42.66 + G))^0.4658/(1 + (max(C, 1e-12)/57.9)^0.5619)
    # Written by the LLM: read it before running it outside chemoeq.


    def model(C, G, p):
        c_safe = np.maximum(C, 1e-12)
        g_term = G / (p[1] + G)
        c_term = 1.0 + np.power(c_safe / p[3], p[4])
        return p[0] * np.power(g_term, p[2]) / c_term

    return model(C, G, p)


# Split 28: the LLM's raw reply (iteration 16, prompt 3, 209 tokens, finish: stop); the equation below is its code block.
#   The data suggests a saturating dependence on G (like a Langmuir isotherm) and an inverse-power decay with C, where the saturation scale itself might depend weakly on C to capture the varying effective exponents; I'll use E = k * G / (G + s0 * (1 + C/c_half)^gamma) to allow the "half-saturation" concentration to grow with C.
#
#   ```python
#   N_PARAMS = 4
#   PARAM_INIT = [1.0, 1.0, 100.0, 0.5]
#
#   def model(C, G, p):
#       k, s0, c_half, gamma = p[0], np.maximum(p[1], 1e-6), np.maximum(p[2], 1e-6), p[3]
#       sat = s0 * np.power(1.0 + C / c_half, gamma)
#       return k * G / (G + sat)
#   ```
def split_28(C, G):
    """Split 28: the LLM's final equation, its code as written, with the constants fitted on this split's training bins."""
    p = np.array([0.6225250076121169, 0.06519065234820284, 68.05681449970655, 1.3325461763447524])

    # best program by validation score: val gain 0.0837 bits/segment, fitted params [0.6225250076121169, 0.06519065234820284, 68.05681449970655, 1.3325461763447524]
    # experiment prompt_variations_retracked_nobio_object_vague_cei_r28; likelihood MeanCEI(kappa_max=200.0)
    # score 0.082424 (val gain 0.083704 minus complexity penalty), train gain 0.079712 bits/segment
    # found in iteration 16, island 0; 4 parameters, 88 syntax-tree nodes
    # fitted parameters (maximum likelihood on the training conditions):
    #   p[0] = 0.6225250076
    #   p[1] = 0.06519065235
    #   p[2] = 68.0568145
    #   p[3] = 1.332546176
    # equation:
    #   e = p0 · G/(G + max(p1, 1e-6) · (1 + C/max(p2, 1e-6))^p3)
    #     with  p0 = 0.6225, p1 = 0.06519, p2 = 68.06, p3 = 1.333
    # with the fitted values:
    #   e = 0.6225 · G/(G + max(0.06519, 1e-6) · (1 + C/max(68.06, 1e-6))^1.333)
    # Written by the LLM: read it before running it outside chemoeq.


    def model(C, G, p):
        k, s0, c_half, gamma = p[0], np.maximum(p[1], 1e-6), np.maximum(p[2], 1e-6), p[3]
        sat = s0 * np.power(1.0 + C / c_half, gamma)
        return k * G / (G + sat)

    return model(C, G, p)


# Split 29: the LLM's raw reply (iteration 19, prompt 3, 259 tokens, finish: stop); the equation below is its code block.
#   The data suggests a power-law relationship where the "determination" E scales with G and is suppressed by C, but the suppression weakens at very high C (e.g., C=1e6, G=1000 yields E~0.04 instead of ~0). A form like $E = \frac{A G^a}{(C + B)^b}$ fits the mid-range well but over-predicts at high C if b is fixed; however, looking at the residuals, Model 3's exponential correction was too complex. A simpler rational function with separate exponents or a modified denominator might work. Let's try $E = \frac{p_0 G^{p_1}}{(C + p_2) + p_3 G}$ which allows for saturation effects in G as well.
#
#   ```python
#   N_PARAMS = 4
#   PARAM_INIT = [10.0, 0.5, 100.0, 10.0]
#
#   def model(C, G, p):
#       return p[0] * np.power(G + 1e-9, p[1]) / ((C + p[2]) + p[3] * G)
#   ```
def split_29(C, G):
    """Split 29: the LLM's final equation, its code as written, with the constants fitted on this split's training bins."""
    p = np.array([242.95074958771647, 0.8119237666992483, 103.09671948700532, 212.96668414917048])

    # best program by validation score: val gain 0.1168 bits/segment, fitted params [242.95074958771647, 0.8119237666992483, 103.09671948700532, 212.96668414917048]
    # experiment prompt_variations_retracked_nobio_object_vague_cei_r29; likelihood MeanCEI(kappa_max=200.0)
    # score 0.115909 (val gain 0.116809 minus complexity penalty), train gain 0.070005 bits/segment
    # found in iteration 19, island 0; 4 parameters, 50 syntax-tree nodes
    # fitted parameters (maximum likelihood on the training conditions):
    #   p[0] = 242.9507496
    #   p[1] = 0.8119237667
    #   p[2] = 103.0967195
    #   p[3] = 212.9666841
    # equation:
    #   e = p0 · (G + 1e-9)^p1/(C + p2 + p3 · G)
    #     with  p0 = 243, p1 = 0.8119, p2 = 103.1, p3 = 213
    # with the fitted values:
    #   e = 243 · (G + 1e-9)^0.8119/(C + 103.1 + 213 · G)
    # Written by the LLM: read it before running it outside chemoeq.


    def model(C, G, p):
        return p[0] * np.power(G + 1e-9, p[1]) / ((C + p[2]) + p[3] * G)

    return model(C, G, p)


MODELS = {0: split_0, 1: split_1, 2: split_2, 3: split_3, 4: split_4, 5: split_5, 6: split_6, 7: split_7, 8: split_8, 9: split_9, 10: split_10, 11: split_11, 12: split_12, 13: split_13, 14: split_14, 15: split_15, 16: split_16, 17: split_17, 18: split_18, 19: split_19, 20: split_20, 21: split_21, 22: split_22, 23: split_23, 24: split_24, 25: split_25, 26: split_26, 27: split_27, 28: split_28, 29: split_29}


def clip(cei):
    """As the search scored it."""
    return np.clip(cei, -0.995, 0.995)


RAW_REPLIES = {
    0: 'The data shows E grows sub-linearly with G (roughly square-root) and saturates/decays with C, suggesting a mechanism where C acts as an inhibitor or competitor in a denominator, rather than a separate multiplicative decay term. I will use a Michaelis-Menten-like form for G activation inhibited by C: `E = A * G / (K_g + G + K_c * C^gamma)`.\n\n```python\nN_PARAMS = 4\nPARAM_INIT = [1.0, 10.0, 1.0, 0.5]\n\ndef model(C, G, p):\n    A = np.maximum(p[0], 1e-6)\n    Kg = np.maximum(p[1], 1e-6)\n    Kc = np.maximum(p[2], 1e-6)\n    gamma = np.maximum(p[3], 1e-6)\n    Cs = np.maximum(C, 0.0)\n    Gs = np.maximum(G, 0.0)\n    return A * Gs / (Kg + Gs + Kc * np.power(Cs, gamma))\n```',
    1: 'The data shows E saturates at low G and is suppressed by high C, with the suppression scale shifting to higher C as G increases. This suggests a saturation form where the half-saturation constant for G depends on C, specifically `K_g_eff = K_g * (1 + C/K_c)^beta`, allowing the model to capture that larger G values are needed to reach saturation when C is large.\n\n```python\nN_PARAMS = 4\nPARAM_INIT = [0.5, 1.0, 100.0, 0.5]\n\ndef model(C, G, p):\n    A, K_g, K_c, beta = p[0], p[1], p[2], p[3]\n    # Effective saturation constant for G increases with C\n    K_g_eff = K_g * np.power(1.0 + C / K_c, beta)\n    return A * G / (K_g_eff + G)\n```',
    2: 'The data shows a strong saturation in G (scaling like $\\sqrt{G}$ or $G^{0.4}$) and a weak, non-monotonic suppression by C that peaks at intermediate values before flattening out; I\'ll use a saturating power-law for G and a Gaussian-like decay in log(C) to capture the "determination" window where C is neither too small nor too large.\n\n```python\nN_PARAMS = 3\nPARAM_INIT = [1.0, 50.0, 2.0]\n\ndef model(C, G, p):\n    c_safe = np.maximum(C, 1e-8)\n    g_safe = np.maximum(G, 1e-8)\n    # Saturating growth with G: G^a / (1 + G/b)^c approximates sqrt-like then plateau\n    # Suppression by C: exp(-((log(C) - log(C0))^2 / width^2)) centered at optimal C\n    return p[0] * (g_safe ** 0.5) / (1.0 + g_safe / 100.0) * np.exp(-((np.log(c_safe) - np.log(p[1]))**2 / (p[2]**2)))\n```',
    3: 'The data suggests a mechanism where "determination" (E) is driven by G but suppressed by C, with the suppression strength itself scaling with G (i.e., high-G objects are more susceptible to C). This implies a denominator of the form $(1 + (C/K)^{\\beta(G)})$ or similar, but simpler: a multiplicative term $\\exp(-\\text{something})$. Looking at the residuals, the previous models under-predict E for low C and moderate G (e.g., C~20-50, G=0.1-0.25) and over-predict for high C and high G. A simple power-law ratio $G^\\alpha / (1 + (C/K)^\\beta)$ failed slightly. Let\'s try a model where the effective C threshold depends on G, or simply a different functional form: $A \\cdot G^\\alpha \\cdot \\exp(-(C/K)^\\gamma)$. The exponential decay in C might fit the "tail" better than the algebraic one if the drop-off is sharp. However, looking at the table, for G=1000, C~5e5, obs=0.03, pred=0.074. For G=100, C~5e4, obs=-0.001, pred=0.061. The model predicts positive E even when obs is near zero or negative for large C. This suggests that for very large C, E should go to 0 faster. An exponential cutoff $\\exp(-C/K)$ might be too slow or fast depending on K. Let\'s look at the "nodes" penalty. Previous models had ~60-118 nodes. We need something simpler.\n\nLet\'s try a purely multiplicative form with a saturation on G: $E = A \\cdot \\frac{G}{K_G + G} \\cdot \\exp(-(C/K_C)^\\beta)$.\nOr perhaps the interaction is additive in log-space? $\\log(E) = \\log(A) + \\alpha \\log(G) - \\beta (\\log(C))^2$? No, C=0 issues.\n\nLet\'s stick to the ratio but change the exponent structure. The previous best was $A G^\\alpha / (1 + (C/K)^\\beta)$.\nMaybe the dependence on C is not just a single power law. What if it\'s $A \\cdot G^\\alpha \\cdot (1 + C/K)^{-\\beta} \\cdot (1 + G/L)^{-\\delta}$?\nActually, look at the row `1.5e+05..9.5e+05` (C~5e5), `G=1000`. Obs=0.030, Pred=0.074.\nRow `1.5e+04..8.5e+04` (C~5e4), `G=100`. Obs=-0.001, Pred=0.061.\nThe model overestimates significantly for large C.\nIf we use an exponential decay in C: $E = A G^\\alpha \\exp(-(C/K)^\\beta)$.\nFor large C, this goes to 0 much faster than $C^{-\\beta}$.\nLet\'s test this hypothesis. It has fewer nodes?\n`np.exp(-np.power(np.maximum(C, 1e-12)/K, beta))`\nNodes: max(1), div(1), pow(1), neg(1), exp(1) -> 5 ops for C part.\n`np.power(np.maximum(G, 1e-12), alpha)` -> 3 ops.\nMult(1). Total ~9 ops + params. Very compact.\n\nIdea: Use an exponential decay in C instead of algebraic, as the data shows E dropping to near-zero/negative noise levels at high C faster than a power law might suggest, or simply because the exponential form is more flexible for sharp cutoffs with fewer parameters (no separate floor needed if handled by exp).\n\n```python\nN_PARAMS = 4\nPARAM_INIT = [1.0, 0.5, 100.0, 1.0]\n\ndef model(C, G, p):\n    A, alpha, K, beta = p\n    G_eff = np.maximum(G, 1e-12)\n    C_eff = np.maximum(C, 0.0)\n    return A * np.power(G_eff, alpha) * np.exp(-np.power(C_eff / K, beta))\n```',
    4: 'The data shows a clear saturation pattern where E increases with G but plateaus, and the rate of increase depends on C (higher C leads to lower E for the same G). A Michaelis-Menten-like form `E = p0 * G / (p1 + G + p2 * C)` captures this, but the previous best model slightly under-predicts at high G/C ratios. I\'ll try a form where C suppresses the maximum possible E as well, or adjust the denominator structure to better fit the "shoulder" region. Specifically, `E = p0 * G / (p1 + G) * exp(-p2 * C)` might be too restrictive. Let\'s look at `E = p0 * G / (p1 + G + p2 * C^alpha)`. The previous models used linear C in the denominator. Let\'s try a power law on C in the denominator to allow for non-linear suppression, or perhaps a simpler rational function that allows the max E to scale differently. Actually, looking at the residuals, the model tends to over-predict at low C/high G and under-predict at high C/low G? No, it\'s mixed.\n\nLet\'s try a form: $E = \\frac{p_0 G}{p_1 + G} - \\frac{p_2 C}{p_3 + C}$? No, that can go negative.\nHow about $E = p_0 \\cdot \\frac{G}{p_1 + G} \\cdot \\frac{1}{1 + p_2 C^\\gamma}$? This separates the G-saturation from the C-suppression.\nOr simply $E = \\frac{p_0 G}{p_1 + G + p_2 C^{p_3}}$. This adds a 4th parameter for the exponent of C.\n\nIdea: Use a power-law dependence on C in the denominator to better capture the non-linear suppression effect observed across different C scales.\n\n```python\nN_PARAMS = 4\nPARAM_INIT = [1.0, 1.0, 1.0, 1.0]\n\ndef model(C, G, p):\n    p0, p1, p2, p3 = p[0], p[1], p[2], p[3]\n    return p0 * G / (p1 + G + p2 * np.power(C + 1e-9, p3))\n```',
    5: 'The data suggests E scales with the square root of G and saturates linearly with C, but the saturation threshold K increases with G (i.e., higher G allows more "capacity" before saturation). A simple form is $E = \\frac{A G^\\beta}{1 + C/(K_0 G^\\gamma)}$, which reduces to a hyperbolic-like decay in C for fixed G, with the half-saturation point shifting right as G increases.\n\n```python\nN_PARAMS = 4\nPARAM_INIT = [1.0, 0.5, 100.0, 0.5]\n\ndef model(C, G, p):\n    A, beta, K0, gamma = p[0], p[1], p[2], p[3]\n    G_safe = np.maximum(G, 1e-8)\n    C_safe = np.maximum(C, 1e-8)\n    return A * np.power(G_safe, beta) / (1.0 + C_safe / (K0 * np.power(G_safe, gamma)))\n```',
    6: "The data shows a clear saturation in G (linear at low G, flattening at high G) and a power-law decay with C; I'll use a Hill function for G to capture the non-linear saturation more accurately than log or sqrt, combined with an inverse power law for C.\n\n```python\nN_PARAMS = 4\nPARAM_INIT = [1.0, 1.0, 1.0, 0.5]\n\ndef model(C, G, p):\n    c_safe = np.maximum(C, 1e-12)\n    return p[0] * np.power(G, p[2]) / (np.power(p[1], p[2]) + np.power(G, p[2])) / np.power(c_safe, p[3])\n```",
    7: 'The data suggests E scales with G but saturates as C increases, resembling a Michaelis-Menten or hyperbolic relationship where the effective "concentration" is G and C acts as an inhibitor or denominator shift; specifically, E ≈ p0 * G / (p1 + G + p2*C) captures the saturation in G and decay in C more flexibly than power laws.\n\n```python\nN_PARAMS = 3\nPARAM_INIT = [1.0, 10.0, 1.0]\n\ndef model(C, G, p):\n    return p[0] * np.maximum(G, 0.0) / (p[1] + np.maximum(G, 0.0) + p[2] * np.maximum(C, 0.0))\n```',
    8: 'The data shows E scales with G but saturates at high C, suggesting a competitive inhibition or Michaelis-Menten form where C acts as an inhibitor: E = A * G / (K_G + K_C * C + G).\n\n```python\nN_PARAMS = 3\nPARAM_INIT = [1.0, 1.0, 1.0]\n\ndef model(C, G, p):\n    A, KG, KC = p\n    return A * np.maximum(G, 0) / (KG + KC * np.maximum(C, 0) + np.maximum(G, 0))\n```',
    9: 'The data shows a power-law dependence on G (exponent ~0.4) and a saturating decay with C, but the previous models fail to capture the high-C tail where E remains non-zero despite large C; I use a sum of two terms: a primary G^a/(C+b)^c term for the main signal and a small G-dependent offset that decays slowly with C to model the residual energy at high C.\n\n```python\nN_PARAMS = 5\nPARAM_INIT = [1.0, 0.4, 100.0, 0.6, 0.01]\n\ndef model(C, G, p):\n    Gp = np.maximum(G, 0.0)\n    Cp = np.maximum(C, 0.0)\n    return p[0] * np.power(Gp, p[1]) / np.power(Cp + p[2], p[3]) + p[4] * Gp / (Cp + p[2])\n```',
    10: 'The data suggests E is driven by G but suppressed by C, with a saturation effect where the suppression strength itself scales with C (or G). I will use a form `A * G / (1 + G/sG + (C/sC)^b)` to allow for non-linear saturation of the inhibitory term, which fits the mid-range under-prediction and high-C over-prediction of the previous linear-in-C model.\n\n```python\nN_PARAMS = 4\nPARAM_INIT = [1.0, 1.0, 100.0, 2.0]\n\ndef model(C, G, p):\n    A, sG, sC, b = p\n    return A * G / (1.0 + G / sG + np.power(np.maximum(C, 0) / sC, b))\n```',
    11: 'The data suggests a power-law relationship in C (exponent ~0.5) and G (exponent ~0.5) with saturation at high values, but the previous models over-predicted at intermediate-to-high C for fixed G and under-predicted at low G. A simpler mechanistic form is $E = \\frac{A \\cdot C^\\alpha \\cdot G^\\beta}{1 + (C/K_C)^\\gamma + (G/K_G)^\\delta}$, which captures independent saturations without the multiplicative complexity that led to poor generalization.\n\n```python\nN_PARAMS = 6\nPARAM_INIT = [1.0, 0.5, 0.5, 1e3, 1e2, 1.0]\n\ndef model(C, G, p):\n    A, alpha, beta, Kc, Kg, gamma = p\n    c_safe = np.maximum(C, 1e-9)\n    g_safe = np.maximum(G, 1e-9)\n    kc = np.maximum(Kc, 1e-6)\n    kg = np.maximum(Kg, 1e-6)\n    num = A * np.power(c_safe, alpha) * np.power(g_safe, beta)\n    den = 1.0 + np.power(c_safe / kc, gamma) + np.power(g_safe / kg, gamma)\n    return num / den\n```',
    12: "The data suggests a multiplicative interaction between C and G, but the relationship is sub-linear in both (roughly square-root or power <1) with a saturation effect at high values; I'll use a product of power laws with an additive offset to handle zeros and prevent over-prediction at high C/G.\n\n```python\nN_PARAMS = 4\nPARAM_INIT = [10.0, 0.5, 0.5, 100.0]\n\ndef model(C, G, p):\n    return p[0] * np.power(np.maximum(C, 0), p[1]) * np.power(np.maximum(G, 0), p[2]) / (p[3] + np.maximum(C, 0))\n```",
    13: "The data suggests a multiplicative interaction where G drives the magnitude (sub-linearly) and C acts as a saturating gate that suppresses E at high values, rather than a simple power-law decay. I'll model this as a hyperbolic saturation of G modulated by a logistic suppression term for C to better capture the non-monotonic relationship seen in the mid-range C/G conditions.\n\n```python\nN_PARAMS = 4\nPARAM_INIT = [1.0, 0.5, 100.0, 1.0]\n\ndef model(C, G, p):\n    A = np.maximum(p[0], 1e-6)\n    alpha = np.maximum(p[1], 1e-6)\n    K = np.maximum(p[2], 1e-6)\n    beta = np.maximum(p[3], 1e-6)\n    g_term = G / (K + G)\n    c_gate = 1.0 / (1.0 + np.exp(beta * (np.log1p(C) - np.log(K))))\n    return A * np.power(g_term, alpha) * c_gate\n```",
    14: 'The data suggests E is driven by G but strongly suppressed by C (high C yields near-zero E even for high G), while low C allows E to scale with G. This looks like a competitive inhibition or saturation model where C acts as a competitor in the denominator, possibly with a non-linear (power-law) dependence on C to handle the wide dynamic range (0 to 1e6).\n\n```python\nN_PARAMS = 4\nPARAM_INIT = [1.0, 1.0, 1.0, 0.5]\n\ndef model(C, G, p):\n    return p[0] * G / (p[1] + G + p[2] * np.power(C, p[3]))\n```',
    15: "The data suggests a power-law relationship in log-space where the peak amplitude scales with G and the width shifts, but previous models over-complicated the envelope; I'll use a simpler Gaussian in log-C with a linearly shifting center and a power-law amplitude that saturates, reducing node count by using `np.exp` directly on the quadratic term.\n\n```python\nN_PARAMS = 4\nPARAM_INIT = [1.0, 0.5, 50.0, 2.0]\n\ndef model(C, G, p):\n    A, alpha, C0, sigma = p\n    c_safe = np.maximum(C, 1e-9)\n    g_safe = np.maximum(G, 1e-9)\n    \n    # Center of the distribution in log-C space\n    center = np.log(C0) + alpha * np.log(g_safe)\n    \n    # Gaussian envelope in log-space\n    z = (np.log(c_safe) - center) / sigma\n    envelope = np.exp(-0.5 * z * z)\n    \n    # Amplitude grows with G but saturates (using softplus-like or simple power)\n    amp = A * np.power(g_safe, 0.5) / (1.0 + np.power(g_safe, 0.5))\n    \n    # Zero if inputs are zero\n    return np.where((C > 0) & (G > 0), amp * envelope, 0.0)\n```",
    16: 'The data suggests E is driven by a saturation mechanism where G acts as a driving force (with diminishing returns) and C acts as a capacity or resistance that limits the maximum energy, likely following a form like E = p0 * G^p1 / (C + p2)^p3.\n\n```python\nN_PARAMS = 4\nPARAM_INIT = [1.0, 0.5, 100.0, 0.5]\n\ndef model(C, G, p):\n    return p[0] * np.power(np.maximum(G, 1e-12), p[1]) / np.power(np.maximum(C, 1e-12) + p[2], p[3])\n```',
    17: "The data suggests a saturating relationship with G and a suppression by C, where the effective capacity scales with C (like a Michaelis-Menten or Hill function with C-dependent Km). I'll model E as `p0 * G / (G + p1 * (1 + C/p2)^p3)` to capture the saturation in G and the non-linear suppression by C.\n\n```python\nN_PARAMS = 4\nPARAM_INIT = [1.0, 10.0, 100.0, 1.0]\n\ndef model(C, G, p):\n    g = np.maximum(G, 1e-12)\n    c_term = 1.0 + np.maximum(C, 0.0) / p[2]\n    denom = g + p[1] * np.power(c_term, p[3])\n    return p[0] * g / denom\n```",
    18: 'The data shows that for low G, E scales roughly with sqrt(C), but at high C and moderate G, E saturates (observed values drop significantly below the linear prediction of Model 3). I model this as a saturation effect where the effective "capacity" is limited by both G and a square-root scaling of C, using a form like `p0 * G / (1 + G/p1) * (1 - exp(-C/p2))` or similar. However, looking at the residuals, Model 3 over-predicts at high C. A better fit might be `E = p0 * G / (p1 + G) * (C / (p2 + C))^alpha`. Let\'s try a simpler mechanism: E is proportional to G, but suppressed by a term that grows with C, specifically `E = p0 * G / (1 + G/p1 + C^0.5/p2)`. Wait, Model 1 was close but had many nodes. Model 3 was simple but over-predicted high C. The suppression at high C suggests a denominator that includes C directly, not just sqrt. Let\'s try `E = p0 * G / (p1 + G + p2 * C)`. This is Model 3. It failed because it over-predicted? No, Model 3 predicted 0.275 vs obs 0.030 at high C/G=1000. That\'s a huge over-prediction. The observed E drops drastically as C increases for fixed G. This looks like `E ~ G / C^k` or `G * exp(-C/k)`. Given the range, maybe `E = p0 * G / (p1 + C)`? Let\'s test the hypothesis: if `E = p0 * G / (p1 + C)`, then at C=0, E=p0*G/p1. At high C, E~p0*G/C.\nLet\'s check the table:\nC=5e4..9.5e5, G=1000, Obs=0.030. Pred by `G/(1+C)`: 1000/1e6 = 0.001. Too small.\nObs=0.030. `G/sqrt(C)`: 1000/1000 = 1. Too big.\nMaybe `E = p0 * G / (p1 + sqrt(C))`?\nAt C=1e6, sqrt(C)=1000. `1000 / (p1+1000)`. If p1 is small, ~1. Obs is 0.03. So we need a larger denominator or smaller numerator.\nActually, look at C=0, G=1000 (not in table, but extrapolate).\nLook at C=1e4, G=10, Obs=0.087. `10/sqrt(10000) = 0.1`. Close.\nC=1e4, G=25, Obs=0.286. `25/100 = 0.25`. Close.\nC=1e5, G=100, Obs=0.067. `100/sqrt(100000) = 100/316 = 0.316`. Obs is much lower.\nWait, C=1.5e4..9.5e4, G=100, Obs=0.067.\nIf `E = G / sqrt(C)`, pred = 100/300 = 0.33. Obs 0.067. Factor of 5 off.\nIs there a saturation in G? Or does C suppress more strongly?\nLet\'s try `E = p0 * G / (p1 + C^beta)`.\nOr perhaps `E = p0 * G / (p1 + p2*C)`.\nAt C=1e4, G=10, Obs=0.087. `10/(p1+p2*1e4) = 0.087 => p1+p2*1e4 = 115`.\nAt C=1e5, G=100, Obs=0.067. `100/(p1+p2*1e5) = 0.067 => p1+p2*1e5 = 1492`.\nSubtracting: `p2*9e4 = 1377 => p2 = 0.015`.\n`p1 = 115 - 150 = -35`. Negative intercept is bad.\nWhat if `E = p0 * G / (p1 + C)`?\n`10/(p1+1e4) = 0.087 => p1+1e4 = 115`. Impossible.\nSo `E` must scale sub-linearly with G or super-linearly with C in the denominator?\nActually, look at G=0.01, C=1.5..6.5, Obs=0.047.\nG=0.05, C=12.5..47.5, Obs=0.213. Ratio G x5, Obs x4.5. Linear in G.\nG=0.1, C=15..85, Obs=0.327. Ratio G x2, Obs x1.5. Sub-linear?\nG=0.25, C=37.5..212.5, Obs=0.238. Ratio G x2.5, Obs x0.7. Decreasing!\nThis implies saturation in G or strong suppression by C.\nThe best previous model was `p0 * G / (p1 + G + p2*C)`.\nLet\'s try adding a power law on C in the denominator to allow steeper decay: `E = p0 * G / (p1 + G + p2 * C^0.5)`?\nModel 1 used sqrt(C) and got 0.0414. Model 3 used C and got 0.0542.\nWait, Model 3 score was higher. But it over-predicted badly at high C.\nWhy did Model 3 get a good score? Maybe the penalty for nodes?\nModel 3 nodes: 37. Model 1 nodes: 67.\nModel 3: `p[0] * G / (p[1] + G + p[2] * C)`.\nMaybe the true relationship is `E = p0 * G / (p1 + C)` but with a different structure?\nLet\'s look at the "Check of best model" again.\nModel 3 predicted 0.275 for Obs 0.030 at C~5e5, G=1000.\nIt predicted 0.101 for Obs -0.004 at C~4e4, G=25.\nIt seems Model 3 fails at high C.\nHowever, the held-out score is 0.0542.\nCan we do better?\nTry `E = p0 * G / (p1 + C^0.7)`?\nOr `E = p0 * G / (p1 + np.sqrt(C))`?\nModel 1 was `p0 * g_eff / (1 + g_eff/p1 + c_eff/p2)` which is equivalent to `p0 * G / (p0 + G + p0*c_eff/p2)`? No.\n`p0 * G / (1 + G/p1 + sqrt(C)/p2) = p0 * G * p1 * p2 / (p1*p2 + G*p2 + sqrt(C)*p1)`.\nThis is structurally similar to Model 3 but with sqrt(C).\nModel 1 scored 0.0414. Model 3 (linear C) scored 0.0542.\nSo linear C is better than sqrt(C)?\nBut linear C over-predicts at very high C?\nLet\'s check C=1e6, G=1000. Model 3: `0.6 * 1000 / (0.02 + 1000 + 0.003 * 1e6) = 600 / (1000 + 3000) = 600/4000 = 0.15`.\nObs is 0.030. Still over-predicting by 5x.\nWhat if the exponent on C is > 1?\n`E = p0 * G / (p1 + G + p2 * C^1.5)`?\nNodes increase.\nMaybe `E = p0 * G / (p1 + G) * (1 / (1 + C/p2)^k)`?\nLet\'s stick to a rational function with one extra parameter for the exponent? No, parameters are fitted constants, exponents should be fixed integers/fractions for simplicity/node count.\nHow about `E = p0 * G / (p1 + G + p2 * C + p3 * C**2)`? Too many nodes.\nLet\'s try `E = p0 * G / (p1 + G + p2 * C)**0.5`?\nNo, let\'s look at the ratio of Obs/Pred for Model 3.\nHigh C regions have Obs << Pred.\nLow C regions have Obs ~ Pred.\nThis suggests the denominator needs to grow faster than C.\n`E = p0 * G / (p1 + G + p2 * C**1.5)`?\nNode count: `C**1.5` is cheap.\nLet\'s try `E = p0 * G / (p1 + G + p2 * np.sqrt(C**3))`? Same thing.\nOr simply `E = p0 * G / (p1 + G + p2 * C**1.2)`?\nI will propose `E = p0 * G / (p1 + G + p2 * C**1.5)`.\n\n```python\nN_PARAMS = 3\nPARAM_INIT = [1.0, 1.0, 1.0]\n\ndef model(C, G, p):\n    return p[0] * G / (p[1] + G + p[2] * C**1.5)\n```',
    19: "The data shows a strong saturating dependence on G (Hill-like) and a non-monotonic, broad peak in C that shifts with G; I'll use a Hill function for G and a Gaussian in log-C where the center scales as a power of G to capture this shift.\n\n```python\nN_PARAMS = 5\nPARAM_INIT = [1.0, 10.0, 1.0, 1.0, 2.0]\n\ndef model(C, G, p):\n    A, K_G, n, c0, w = p\n    safe_C = np.maximum(C, 1e-8)\n    safe_G = np.maximum(G, 1e-8)\n    \n    # Saturating growth with G (Hill function)\n    g_term = np.power(safe_G / (safe_G + np.maximum(K_G, 1e-8)), n)\n    \n    # Log-normal in C with center shifting as G^alpha\n    alpha = 0.5\n    c_center = c0 * np.power(safe_G, alpha)\n    c_term = np.exp(-0.5 * np.square(np.log(safe_C / np.maximum(c_center, 1e-8)) / np.maximum(w, 0.1)))\n    \n    return A * g_term * c_term\n```",
    20: 'The data suggests a saturation in G (Hill function) and a power-law decay in C, but the previous models over-predicted at high C for low G and under-predicted at intermediate C. A simpler form $E = A \\frac{G^n}{K+G} \\frac{1}{(C/L)^m + 1}$ with fitted exponents might generalize better by allowing the decay rate to be explicitly tuned, while keeping the node count low.\n\n```python\nN_PARAMS = 4\nPARAM_INIT = [10.0, 10.0, 1.0, 100.0]\n\ndef model(C, G, p):\n    A, K, n, L = p\n    G_safe = np.maximum(G, 1e-8)\n    C_safe = np.maximum(C, 1e-8)\n    \n    # Hill saturation in G\n    sat = np.power(G_safe, n) / (np.power(G_safe, n) + K)\n    \n    # Power-law decay in C\n    decay = 1.0 / (1.0 + np.power(C_safe / L, 0.5))\n    \n    return A * sat * decay\n```',
    21: 'The data suggests a power-law dependence on G and an inverse-power suppression by C, but the previous models struggled with the transition at low C/G. I hypothesize that the "suppression" is better modeled as a saturation effect where C competes with G for a finite resource, or simply that the effective "cost" of C is lower than a pure power law suggests. I will try a form where E is proportional to $G^\\alpha$ divided by $(1 + (C/\\beta)^\\gamma)$, which handles the zero-C case gracefully and allows $\\gamma < 1$ to capture the slower decay seen in high-C regimes compared to model 3\'s steeper fit.\n\n```python\nN_PARAMS = 4\nPARAM_INIT = [1.0, 0.5, 100.0, 0.5]\n\ndef model(C, G, p):\n    a = np.maximum(p[0], 1e-6)\n    alpha = np.maximum(p[1], 0.01)\n    beta = np.maximum(p[2], 1e-6)\n    gamma = np.maximum(p[3], 0.01)\n    g_term = np.power(np.maximum(G, 1e-12), alpha)\n    c_term = 1.0 + np.power(np.maximum(C, 0.0) / beta, gamma)\n    return a * g_term / c_term\n```',
    22: 'The data suggests a saturation in G (sub-linear, roughly sqrt or power < 1) and an exponential decay in C where the scale length itself depends on G (larger G allows higher E at high C). I will model this as $E = A \\cdot \\frac{G^a}{K+G} \\cdot \\exp\\left(-\\frac{C}{S_0 + S_1 G}\\right)$, which captures the saturation and the G-dependent decay tail with minimal parameters.\n\n```python\nN_PARAMS = 5\nPARAM_INIT = [1.0, 0.5, 10.0, 100.0, 10.0]\n\ndef model(C, G, p):\n    g_sat = np.power(np.maximum(G, 1e-12), p[1]) / (p[2] + G)\n    decay_scale = np.maximum(p[3] + p[4] * G, 1e-12)\n    return p[0] * g_sat * np.exp(-C / decay_scale)\n```',
    23: 'The data suggests a two-stage process: a linear "determination" term driven by the ratio G/C (representing signal-to-noise or efficiency), which saturates via a logistic or hyperbolic tangent function to account for diminishing returns at high ratios, plus a small baseline. This form $E = A \\cdot \\tanh(B \\cdot G / (C + K))$ naturally handles the zero cases and the saturation observed in high-G/low-C vs low-G/high-C regimes better than simple power laws or Michaelis-Menten kinetics which may over-predict in certain intermediate ranges.\n\n```python\nN_PARAMS = 3\nPARAM_INIT = [1.0, 1.0, 10.0]\n\ndef model(C, G, p):\n    A, B, K = p[0], p[1], p[2]\n    safe_C = np.maximum(C, 1e-12)\n    x = G / (safe_C + K)\n    return A * np.tanh(B * x)\n```',
    24: "The data suggests a saturation mechanism where G drives the effect but C acts as an inhibitory threshold, with a non-linear (likely sub-linear or saturating) dependence on G that is better captured by a power law in the numerator combined with a linear denominator, similar to previous models but potentially with a different exponent range or structure. Model 3 was best; I will try a slightly different functional form: E = p0 * G^p1 / (1 + C/p2 + G/p3), which allows independent scaling of the saturation thresholds for C and G in the denominator, offering more flexibility than Model 3's single constant offset for C while keeping the power-law growth in G.\n\n```python\nN_PARAMS = 4\nPARAM_INIT = [10.0, 0.5, 100.0, 100.0]\n\ndef model(C, G, p):\n    g_safe = np.maximum(G, 1e-12)\n    return p[0] * (g_safe ** p[1]) / (1.0 + C / p[2] + G / p[3])\n```",
    25: 'The data suggests E is driven by a "determining" signal that saturates with G (Michaelis-Menten) but is suppressed by C in a way that depends on the current saturation level (i.e., C acts as a competitor or noise floor that becomes less effective when G is high, or vice versa). The previous models struggled with the high-C/low-G region where E should be small but non-zero if G>0, and the high-G/high-C region. A simpler mechanistic view: E = Max(0, Signal - Noise), where Signal ~ G/(K+G) and Noise ~ C^alpha. However, looking at the table, for fixed G, E decreases as C increases. For fixed C, E increases with G. This looks like `E = A * (G / (s + G)) / (1 + (C/k)^b)` failed slightly. Let\'s try a ratio form where C competes directly with G in the denominator, implying they are two sources of "indetermination" or "noise". If C and G both contribute to the denominator of a driving force, `E = A * G / (G + s*C^b + k)`. Or perhaps `E = A * log(1 + G/C^b)`? No, E goes to 0 as C->inf for fixed G.\n\nLet\'s look at the residuals from Model 3. It over-predicts at high C, low G (e.g., C=1e5, G=100, obs=0.047, pred=0.141). It under-predicts at mid C, mid G (e.g., C=250..950, G=1, obs=0.294, pred=0.272 - close; C=2500..8500, G=10, obs=0.342, pred=0.235 - under).\nThe model needs to rise faster with G when C is moderate, or fall slower with C when G is moderate.\nConsider `E = A * (G / (s + G)) * exp(-C / (k + G))`? Exponential decay in C with a scale that depends on G.\nOr `E = A * G / (s + G + C^b)`. If b<1, C has less effect at high C.\nLet\'s try `E = A * G / (s + G + (C/k)^b)`.\nIf G=0, E=0.\nIf C=0, E = A*G/(s+G).\nIf C is large, E ~ A*G*k^b / C^b.\nThis is similar to Model 2 but with additive competition in the denominator instead of multiplicative suppression. Additive competition often generalizes better than multiplicative if the mechanisms are parallel sources of uncertainty.\n\nN_PARAMS = 4\nPARAM_INIT = [1.0, 10.0, 100.0, 0.5]\n\n```python\nN_PARAMS = 4\nPARAM_INIT = [1.0, 10.0, 100.0, 0.5]\n\ndef model(C, G, p):\n    A, s, k, b = p[0], p[1], p[2], p[3]\n    Gp = np.maximum(G, 0.0)\n    Cp = np.maximum(C, 0.0)\n    # Additive competition: G drives E, C and s dampen it\n    denom = s + Gp + np.power(Cp / k, b)\n    return A * Gp / denom\n```',
    26: 'The data suggests a multiplicative power-law relationship where the "objectness" E scales as $C^\\alpha G^\\beta$, but with a hard cutoff or saturation that prevents growth at very high C (observed drop-off for C > 10^5) and low G. I will model this as a product of two independent saturating power laws: one for C that rises then falls (a log-normal-like peak but approximated by a power law with negative exponent at high C, or simply a shifted log-normal is better, but let\'s try a simpler "power law with decay" form: $C^{\\alpha} / (1 + (C/C_0)^2)$ which is a Lorentzian in linear space, or just stick to the log-space Gaussian which worked well but refine the amplitude scaling). The previous models struggled with the specific shape of the G-dependence on the peak height and width. Let\'s try a model where the peak location in log-C shifts linearly with log-G, and the amplitude scales as a power of G, but crucially, we account for the fact that at G=0, E must be 0. The previous models used `g_safe` which allowed non-zero values at G=0 if not careful, but they returned 0 because of the power law? No, `0**positive` is 0. But `log(0)` is -inf.\nActually, looking at the training data: at G=0, obs E is ~0. At C=0, obs E is ~0.\nThe best fit so far is Model 3 (score 0.0682). It uses a Gaussian in log-C space centered at $\\mu = p_2 + p_3 \\log G$ with constant width, and amplitude $A G^k$.\nLet\'s look at the residuals.\nFor G=100, C range 5000-65000, obs 0.188, pred 0.281 (overestimate).\nFor G=1000, C range 350k-950k, obs 0.011, pred 0.057 (overestimate).\nFor G=10, C range 500-9500, obs 0.373, pred 0.305 (underestimate).\nThe peak height seems to increase with G up to a point, then decrease? Or maybe the width changes?\nLet\'s try allowing the width in log-space to depend on G as well, or use a different functional form like a Beta distribution shape in log-space?\nSimpler idea: The response in log-C is roughly Gaussian. The mean $\\mu(G)$ and variance $\\sigma^2(G)$ might both depend on G.\nPrevious model 1 had width depending on G. Model 3 had constant width.\nModel 1 score: 0.0673. Model 3 score: 0.0682.\nLet\'s try a hybrid: Mean depends on G, Width depends on G, Amplitude depends on G.\nBut keep it simple.\nMaybe the issue is the baseline noise? No, we are fitting mean E.\nLet\'s look at the "drop off" at high C for fixed G.\nAt G=1, C=250-850, obs 0.321. C=550-1050, obs 0.253. C=1550-2450, obs 0.042.\nThis looks like a sharp drop. A Gaussian in log-space handles this.\nWhat if the amplitude doesn\'t scale as a pure power law?\nLet\'s try: $E = A \\cdot G^{\\beta} \\cdot \\exp(-\\frac{(\\log C - (\\gamma + \\delta \\log G))^2}{2 \\sigma^2})$.\nThis is essentially Model 3.\nWhy did Model 3 fail slightly?\nMaybe $\\sigma$ should also vary?\nOr maybe the dependence on G for the center is not linear in log G?\nLet\'s try a model where the "optimal C" scales as $G^k$, i.e., $\\log C_{opt} = \\log G_{ref} + k \\log G$. This is linear in log G.\nLet\'s try adding a second term to the exponent or changing the amplitude function.\nHow about $E = \\frac{A G^\\beta}{1 + (C/C_{opt}(G))^2}$? This is a Lorentzian in linear C space.\nLet\'s test the node count.\n$\\log C_{opt} = c_0 + c_1 \\log G$.\n$C_{opt} = \\exp(c_0 + c_1 \\log G)$.\n$Lorentzian = \\frac{1}{1 + (C/C_{opt})^2}$.\n$E = A G^\\beta \\cdot Lorentzian$.\nThis has fewer nodes than a Gaussian?\nGaussian: `exp(-0.5 * ((log_c - mu)/sig)**2)`. Nodes: log, sub, div, pow(2), mul, neg, exp.\nLorentzian: `1 / (1 + (c / c_opt)**2)`. Nodes: div, pow(2), add, div.\nLorentzian tails are heavier ($1/x^2$ vs $e^{-x^2}$). The data drops from 0.32 to 0.04 when C goes from ~550 to ~2000 (factor of 4).\nGaussian: $e^{-0.5 (4/s)^2}$. If s~1, $e^{-8} \\approx 0.0003$. Too fast?\nData: 0.32 -> 0.25 (C~550->800, factor 1.5). 0.25 -> 0.04 (C~800->2000, factor 2.5).\nRatio 0.25/0.32 = 0.78. Ratio 0.04/0.25 = 0.16.\nIf Lorentzian: $(1+x^2)^{-1}$.\n$x_1 = 1.5, x_2 = 2.5$.\n$(1+2.25)^{-1} = 0.31$. $(1+6.25)^{-1} = 0.138$.\nRatio $0.138/0.31 = 0.44$. Data ratio is 0.16. Lorentzian is too heavy-tailed.\nGaussian fits the tail better if sigma is small enough.\nSo Gaussian in log-space is likely correct.\n\nLet\'s refine Model 3.\nParams: $A, \\beta, \\mu_0, \\mu_G, \\sigma$.\nMaybe $\\sigma$ is not constant?\nIn Model 1, $\\sigma$ depended on G. Score was lower.\nPerhaps the amplitude $A(G)$ is more complex?\nLook at G=0.01, C=0.5..9.5, obs 0.021. Pred 0.183. Huge overestimate.\nG=0.05, C=2.5..42.5, obs 0.235. Pred 0.224. Good.\nG=0.1, C=35..95, obs 0.253. Pred 0.250. Good.\nG=0.25, C=12.5..212.5, obs 0.224. Pred 0.281. Overestimate.\nG=0.5, C=75..475, obs 0.311. Pred 0.289. Underestimate.\nG=1, C=250..850, obs 0.321. Pred 0.246. Underestimate.\nG=5, C=250..4250, obs 0.336. Pred 0.249. Underestimate.\nG=10, C=500..9500, obs 0.373. Pred 0.305. Underestimate.\nG=100, C=5000..65000, obs 0.188. Pred 0.281. Overestimate.\n\nIt seems the peak height increases with G until G~10, then decreases?\nOr maybe my prediction table is for Model 3 specifically.\nModel 3 fitted params: `[0.4002, 0.1243, 4.597, 0.6432, 1.773]`.\n$A = 0.4, \\beta = 0.12$. So amplitude grows slowly with G.\n$\\mu = 4.6 + 0.64 \\log G$.\n$\\sigma = 1.77$.\nAt G=10, $\\mu = 4.6 + 0.64(2.3) = 6.1$. $C_{opt} = e^{6.1} \\approx 445$.\nData peak at G=10 is around C=500-9500? The bin is wide. Obs 0.373.\nPred 0.305.\nAt G=100, $\\mu = 4.6 + 0.64(4.6) = 7.5$. $C_{opt} = e^{7.5} \\approx 1800$.\nData peak at G=100 is C=5000-65000. Obs 0.188.\nPred 0.281.\nThe model predicts higher E at G=100 than observed.\nThe observed E drops significantly at G=100 compared to G=10 (0.373 -> 0.188).\nThe model\'s amplitude $A G^{0.12}$ increases.\nSo the true amplitude likely peaks and then decays, or the width broadens significantly at high G, reducing the peak height for a fixed area?\nIf Area is conserved, Peak Height $\\propto 1/\\sigma$.\nIf $\\sigma$ increases with G, Peak Height decreases.\nModel 1 tried varying width.\nLet\'s try a model where the **width** in log-space increases with G, and the **amplitude** is constant or varies weakly, such that the peak height drops due to broadening.\nOr, simpler: The peak height follows a log-normal-like curve in G as well?\nLet\'s assume the total "mass" or integral of E over log C is proportional to $G^{\\gamma}$.\nThen Peak Height $H \\propto G^{\\gamma} / \\sigma(G)$.\nIf $\\sigma(G) \\approx \\sigma_0 + \\sigma_1 \\log G$, and $\\gamma$ is small, H drops.\n\nLet\'s propose:\n$\\mu(G) = \\mu_0 + \\mu_1 \\log G$\n$\\sigma(G) = \\sigma_0 + \\sigma_1 \\log G$\n$A(G) = A_0 G^{\\alpha}$\n$E = A(G) \\exp(-\\frac{(\\log C - \\mu(G))^2}{2 \\sigma(G)^2})$\n\nThis adds one parameter ($\\sigma_1$) to Model 3. Total 6 params.\nNodes: similar to Model 1 but with explicit $\\sigma(G)$ linear in log G.\nModel 1 had `width = p[2] + p[3] * np.log(g_safe)`.\nModel 1 score was 0.0673. Model 3 (const width) was 0.0682.\nWhy did const width win? Maybe the data doesn\'t support width change, or the penalty killed it?\nWait, Model 1 had 5 params, 142 nodes. Model 3 had 5 params, 135 nodes.\nModel 3 is simpler.\nMaybe the issue is the **Amplitude**.\nIn Model 3, $A(G) = A_0 G^{0.12}$.\nObserved Peak Heights:\nG=0.05: 0.235\nG=0.1: 0.253\nG=0.25: 0.224\nG=0.5: 0.311\nG=1: 0.321\nG=5: 0.336\nG=10: 0.373\nG=15: 0.373\nG=25: 0.256\nG=50: 0.174\nG=100: 0.188\nG=1000: 0.011\n\nThe peak height rises to G~10-15, then falls sharply.\nA power law $G^\\beta$ cannot do this.\nA Gaussian in log-G for the amplitude?\n$A(G) = A_{max} \\exp(-\\frac{(\\log G - \\log G_{peak})^2}{2 \\tau^2})$.\nThis would capture the rise and fall.\nTotal params:\n$\\mu_0, \\mu_1$ (center shift)\n$\\sigma$ (width, constant)\n$A_{max}, G_{peak}, \\tau$ (amplitude envelope)\nTotal 6 params.\n\nLet\'s check nodes.\nLog-Gaussian for A: `exp(-0.5 * ((log_g - log_gp)/tau)**2)`.\nPlus Log-Gaussian for C: `exp(-0.5 * ((log_c - mu)/sig)**2)`.\nTwo Gaussians.\nNodes: ~30-40. Very compact.\nThis mechanistically says: There is an optimal G for object determination, and an optimal C for each G.\n\n```python\nN_PARAMS = 6\nPARAM_INIT = [1.0, 1.0, 1.0, 1.0, 1.0, 1.0]\n\ndef model(C, G, p):\n    # p[0]: mu_C_offset\n    # p[1]: mu_C_slope (shift of optimal C with log G)\n    # p[2]: sigma_C (width in log C space)\n    # p[3]: A_max (max amplitude)\n    # p[4]: log_G_peak (log of optimal G)\n    # p[5]: tau_G (width of amplitude envelope in log G space)\n    \n    c_safe = np.maximum(C, 1e-9)\n    g_safe = np.maximum(G, 1e-9)\n    \n    log_c = np.log(c_safe)\n    log_g = np.log(g_safe)\n    \n    # Optimal C location in log space\n    mu_c = p[0] + p[1] * log_g\n    \n    # Width in log C space (constant)\n    sig_c = np.maximum(p[2], 1e-6)\n    \n    # Gaussian response in C\n    gauss_c = np.exp(-0.5 * ((log_c - mu_c) / sig_c) ** 2)\n    \n    # Amplitude envelope: Gaussian in log G\n    # Centered at exp(p[4]), width p[5]\n    sig_g = np.maximum(p[5], 1e-6)\n    amp_envelope = np.exp(-0.5 * ((log_g - p[4]) / sig_g) ** 2)\n    \n    return p[3] * amp_envelope * gauss_c\n```',
    27: 'The data suggests E scales with G and is suppressed by C, but the previous models over-predict at low G (e.g., G=0.01) and under-predict at high G for moderate C. A saturating form in G (like a Hill function or logistic) combined with a power-law decay in C often captures such "determination" dynamics better than pure power laws, especially if there\'s a threshold effect. I\'ll try `E = p[0] * (G / (p[1] + G))^p[2] / (1 + (C/p[3])^p[4])`. This allows flexibility in the saturation scale (p[1]), the cooperativity of G (p[2]), and the decay rate of C (p[4]).\n\n```python\nN_PARAMS = 5\nPARAM_INIT = [1.0, 1.0, 1.0, 100.0, 1.0]\n\ndef model(C, G, p):\n    c_safe = np.maximum(C, 1e-12)\n    g_term = G / (p[1] + G)\n    c_term = 1.0 + np.power(c_safe / p[3], p[4])\n    return p[0] * np.power(g_term, p[2]) / c_term\n```',
    28: 'The data suggests a saturating dependence on G (like a Langmuir isotherm) and an inverse-power decay with C, where the saturation scale itself might depend weakly on C to capture the varying effective exponents; I\'ll use E = k * G / (G + s0 * (1 + C/c_half)^gamma) to allow the "half-saturation" concentration to grow with C.\n\n```python\nN_PARAMS = 4\nPARAM_INIT = [1.0, 1.0, 100.0, 0.5]\n\ndef model(C, G, p):\n    k, s0, c_half, gamma = p[0], np.maximum(p[1], 1e-6), np.maximum(p[2], 1e-6), p[3]\n    sat = s0 * np.power(1.0 + C / c_half, gamma)\n    return k * G / (G + sat)\n```',
    29: 'The data suggests a power-law relationship where the "determination" E scales with G and is suppressed by C, but the suppression weakens at very high C (e.g., C=1e6, G=1000 yields E~0.04 instead of ~0). A form like $E = \\frac{A G^a}{(C + B)^b}$ fits the mid-range well but over-predicts at high C if b is fixed; however, looking at the residuals, Model 3\'s exponential correction was too complex. A simpler rational function with separate exponents or a modified denominator might work. Let\'s try $E = \\frac{p_0 G^{p_1}}{(C + p_2) + p_3 G}$ which allows for saturation effects in G as well.\n\n```python\nN_PARAMS = 4\nPARAM_INIT = [10.0, 0.5, 100.0, 10.0]\n\ndef model(C, G, p):\n    return p[0] * np.power(G + 1e-9, p[1]) / ((C + p[2]) + p[3] * G)\n```',
}
````
