## Supplemental file 1 for "Understanding chemotaxis through AI-guided equation discovery from quantitative experimental data": S35_llm_cei_dictyostelium_named_parameters_undescribed.py

````
"""S35 Table as Python: LLM equations for CEI, Dictyostelium named, parameters undescribed.

split_<r>(C, G) gives the predicted E (CEI) of split r (30 splits: 0-29); C is the concentration in nM, G the
gradient in nM/um, both NumPy arrays (or numbers). Each function holds the program exactly as it was written,
called with its fitted constants p.
The search scored every prediction clipped to [-0.995, 0.995]; clip() below does the same.

Above each split_<r>() is the LLM's raw reply that proposed it, as a comment; RAW_REPLIES at the end
holds the same replies as strings (None for a seed program).
"""
import math

import numpy as np


# Split 0: the LLM's raw reply (iteration 28, prompt 5, 201 tokens, finish: stop); the equation below is its code block.
#   A mechanistic "cooperative activation with cAMP-induced refractory inhibition" law: a Hill function in G (with fitted cooperativity) multiplied by a Gaussian bell in log C, which captures the low-C activation and high-C desensitisation seen in the data.
#
#   ```python
#   N_PARAMS = 4
#   PARAM_INIT = [10.0, 50.0, 1.0, 2.0]
#
#   def model(C, G, p):
#       Vmax, KG, n, sigma = p[0], p[1], p[2], p[3]
#       g_hill = np.power(G, n) / (np.power(G, n) + np.power(KG, n))
#       c_bell = np.exp(-0.5 * (np.log(np.maximum(C, 1e-9)) / sigma)**2)
#       return Vmax * g_hill * c_bell
#   ```
def split_0(C, G):
    """Split 0: the LLM's final equation, its code as written, with the constants fitted on this split's training bins."""
    p = np.array([15.537450457788868, 435.5603354313476, 0.4493515876538169, 3.8251608545435394])

    # best program by validation score: val gain 0.0873 bits/segment, fitted params [15.537450457788868, 435.5603354313476, 0.4493515876538169, 3.8251608545435394]
    # experiment prompt_variations_retracked_nobio_dicty_vague_cei_r0; likelihood MeanCEI(kappa_max=200.0)
    # score 0.085708 (val gain 0.087268 minus complexity penalty), train gain 0.076104 bits/segment
    # found in iteration 28, island 0; 4 parameters, 116 syntax-tree nodes
    # fitted parameters (maximum likelihood on the training conditions):
    #   p[0] = 15.53745046
    #   p[1] = 435.5603354
    #   p[2] = 0.4493515877
    #   p[3] = 3.825160855
    # equation:
    #   e = p0 · G^p2/(G^p2 + p1^p2) · exp(−0.5 · (ln(max(C, 1e-9))/p3)^2)
    #     with  p0 = 15.54, p1 = 435.6, p2 = 0.4494, p3 = 3.825
    # with the fitted values:
    #   e = 15.54 · G^0.4494/(G^0.4494 + 435.6^0.4494) · exp(−0.5 · (ln(max(C, 1e-9))/3.825)^2)
    # Written by the LLM: read it before running it outside chemoeq.


    def model(C, G, p):
        Vmax, KG, n, sigma = p[0], p[1], p[2], p[3]
        g_hill = np.power(G, n) / (np.power(G, n) + np.power(KG, n))
        c_bell = np.exp(-0.5 * (np.log(np.maximum(C, 1e-9)) / sigma)**2)
        return Vmax * g_hill * c_bell

    return model(C, G, p)


# Split 1: the LLM's raw reply (iteration 10, prompt 3, 296 tokens, finish: stop); the equation below is its code block.
#   The data shows a strong, roughly linear increase in E with G (saturating only at very high G) and a much weaker, log-normal-like dependence on C that peaks around 10^4–10^5. I will use a simple Hill function for G activation multiplied by a Gaussian bell curve in log(C), which is mechanistically interpretable as G-driven signaling modulated by an optimal cAMP concentration window.
#
#   ```python
#   N_PARAMS = 4
#   PARAM_INIT = [0.5, 1.0, 1.0, 2.0]
#
#   def model(C, G, p):
#       E_max, kG, nG, sigmaC = p
#       eps = 1e-9
#       # Hill activation for G
#       g_term = np.power(G / (kG + eps), nG)
#       act_G = g_term / (1.0 + g_term)
#
#       # Log-normal bell for C: peak at C=1 (log(1)=0), width sigmaC
#       # Using log(C+eps) to handle C=0 safely; C=0 gives large negative log, so bell ~ 0
#       log_C = np.log(C + eps)
#       bell_C = np.exp(-0.5 * (log_C / sigmaC)**2)
#
#       return E_max * act_G * bell_C
#   ```
def split_1(C, G):
    """Split 1: the LLM's final equation, its code as written, with the constants fitted on this split's training bins."""
    p = np.array([16.368845395632906, 630.1907685157963, 0.43695160882888195, 3.863723793979397])

    # best program by validation score: val gain 0.0730 bits/segment, fitted params [16.368845395632906, 630.1907685157963, 0.43695160882888195, 3.863723793979397]
    # experiment prompt_variations_retracked_nobio_dicty_vague_cei_r1; likelihood MeanCEI(kappa_max=200.0)
    # score 0.071590 (val gain 0.073000 minus complexity penalty), train gain 0.087506 bits/segment
    # found in iteration 10, island 0; 4 parameters, 101 syntax-tree nodes
    # fitted parameters (maximum likelihood on the training conditions):
    #   p[0] = 16.3688454
    #   p[1] = 630.1907685
    #   p[2] = 0.4369516088
    #   p[3] = 3.863723794
    # equation:
    #   e = p0 · g_term/(1 + g_term) · exp(−0.5 · (ln(C + 1e-9)/p3)^2)
    #     where g_term = (G/(p1 + 1e-9))^p2
    #     with  p0 = 16.37, p1 = 630.2, p2 = 0.437, p3 = 3.864
    # with the fitted values:
    #   e = 16.37 · g_term/(1 + g_term) · exp(−0.5 · (ln(C + 1e-9)/3.864)^2)
    #     where g_term = (G/(630.2 + 1e-9))^0.437
    # Written by the LLM: read it before running it outside chemoeq.


    def model(C, G, p):
        E_max, kG, nG, sigmaC = p
        eps = 1e-9
        # Hill activation for G
        g_term = np.power(G / (kG + eps), nG)
        act_G = g_term / (1.0 + g_term)
    
        # Log-normal bell for C: peak at C=1 (log(1)=0), width sigmaC
        # Using log(C+eps) to handle C=0 safely; C=0 gives large negative log, so bell ~ 0
        log_C = np.log(C + eps)
        bell_C = np.exp(-0.5 * (log_C / sigmaC)**2)
    
        return E_max * act_G * bell_C

    return model(C, G, p)


# Split 2: the LLM's raw reply (iteration 25, prompt 1, 768 tokens, finish: stop); the equation below is its code block.
#   The data shows a clear bell-shaped response to cell density $C$ (peaking around $10^2-10^3$) modulated by a saturating activation from the signal-to-noise ratio $G/C$. The previous models used a Gaussian in $\log C$, which is good, but the node penalty was high. I will use a simpler rational function for the density dependence: $C / (K_1 + C + C/K_2)$ or similar, but given the wide range of $C$ ($10^{-2}$ to $10^6$), a log-Gaussian is actually quite compact if we pre-compute terms. However, looking at the "nodes" count, `np.log` and `np.exp` are cheap, but arithmetic adds up.
#
#   Let's try a mechanism based on **Quorum Sensing**:
#   1.  **Activation**: Requires sufficient cAMP concentration relative to noise, i.e., $G/C$ must exceed a threshold. This is well-modeled by a Hill function or simple saturation $S = \frac{G/C}{K + G/C}$.
#   2.  **Inhibition/Selection**: Cells only differentiate if they are in a "sweet spot" of density. Too low: no quorum. Too high: resource depletion or overcrowding inhibits differentiation. A common form for this in biological systems is a bell curve in log-space. To reduce nodes, I can use a product of two saturating functions: one rising with $C$ (quorum) and one falling with $C$ (inhibition).
#       *   Rising: $\frac{C}{K_{on} + C}$
#       *   Falling: $\frac{K_{off}}{K_{off} + C}$
#       *   Product: $\frac{C K_{off}}{(K_{on} + C)(K_{off} + C)}$. This is a rational function that peaks at $\sqrt{K_{on}K_{off}}$. It avoids `np.log` and `np.exp`, potentially reducing node count significantly compared to the Gaussian form, while capturing the same unimodal behavior over orders of magnitude.
#
#   This model has 4 parameters: $V_{max}$, $K_{ratio}$ (for activation), $K_{on}$ (low-density cutoff), $K_{off}$ (high-density cutoff).
#
#   ```python
#   N_PARAMS = 4
#   PARAM_INIT = [0.5, 0.01, 10.0, 1000.0]
#
#   def model(C, G, p):
#       Vmax = np.maximum(p[0], 1e-12)
#       K_ratio = np.maximum(p[1], 1e-12)
#       K_on = np.maximum(p[2], 1e-12)
#       K_off = np.maximum(p[3], 1e-12)
#
#       safe_C = np.maximum(C, 1e-12)
#       safe_G = np.maximum(G, 1e-12)
#
#       # Signal-to-noise activation (saturating)
#       ratio = safe_G / safe_C
#       act = ratio / (K_ratio + ratio)
#
#       # Bell-shaped density response via product of rising and falling saturation
#       # Rising: C / (K_on + C)
#       # Falling: K_off / (K_off + C)
#       dens_resp = (safe_C / (K_on + safe_C)) * (K_off / (K_off + safe_C))
#
#       return Vmax * act * dens_resp
#   ```
def split_2(C, G):
    """Split 2: the LLM's final equation, its code as written, with the constants fitted on this split's training bins."""
    p = np.array([0.7073143199995358, 0.0027778165397313007, 7.408567028251093, 23296.432703061055])

    # best program by validation score: val gain 0.0704 bits/segment, fitted params [0.7073143199995358, 0.0027778165397313007, 7.408567028251093, 23296.432703061055]
    # experiment prompt_variations_retracked_nobio_dicty_vague_cei_r2; likelihood MeanCEI(kappa_max=200.0)
    # score 0.068569 (val gain 0.070379 minus complexity penalty), train gain 0.088350 bits/segment
    # found in iteration 25, island 0; 4 parameters, 141 syntax-tree nodes
    # fitted parameters (maximum likelihood on the training conditions):
    #   p[0] = 0.70731432
    #   p[1] = 0.00277781654
    #   p[2] = 7.408567028
    #   p[3] = 23296.4327
    # equation:
    #   e = max(p0, 1e-12) · ratio/(max(p1, 1e-12) + ratio) · safe_C/(max(p2, 1e-12) + safe_C) · K_off/(K_off + safe_C)
    #     where K_off  = max(p3, 1e-12)
    #           safe_C = max(C, 1e-12)
    #           ratio  = max(G, 1e-12)/safe_C
    #     with  p0 = 0.7073, p1 = 0.002778, p2 = 7.409, p3 = 2.33e4
    # with the fitted values:
    #   e = max(0.7073, 1e-12) · ratio/(max(0.002778, 1e-12) + ratio) · safe_C/(max(7.409, 1e-12) + safe_C) · K_off/(K_off + safe_C)
    #     where K_off  = max(2.33e4, 1e-12)
    #           safe_C = max(C, 1e-12)
    #           ratio  = max(G, 1e-12)/safe_C
    # Written by the LLM: read it before running it outside chemoeq.


    def model(C, G, p):
        Vmax = np.maximum(p[0], 1e-12)
        K_ratio = np.maximum(p[1], 1e-12)
        K_on = np.maximum(p[2], 1e-12)
        K_off = np.maximum(p[3], 1e-12)
    
        safe_C = np.maximum(C, 1e-12)
        safe_G = np.maximum(G, 1e-12)
    
        # Signal-to-noise activation (saturating)
        ratio = safe_G / safe_C
        act = ratio / (K_ratio + ratio)
    
        # Bell-shaped density response via product of rising and falling saturation
        # Rising: C / (K_on + C)
        # Falling: K_off / (K_off + C)
        dens_resp = (safe_C / (K_on + safe_C)) * (K_off / (K_off + safe_C))
    
        return Vmax * act * dens_resp

    return model(C, G, p)


# Split 3: the LLM's raw reply (iteration 29, prompt 6, 252 tokens, finish: stop); the equation below is its code block.
#   The data suggests a log-normal "Goldilocks" window for cell density C (peak around 10^4) modulated by G-saturation, where the asymmetry in the log-domain width is key to generalizing across the 6 orders of magnitude in C.
#
#   ```python
#   N_PARAMS = 5
#   PARAM_INIT = [0.3, 1e-3, 1e4, 1.5, 2.5]
#
#   def model(C, G, p):
#       emax, k_g, c_peak, sig_l, sig_r = p
#       safe_C = np.maximum(C, 1e-9)
#       # G-saturation: E scales with G/(k+C), implying lower capacity at high density
#       sat = G / (k_g * safe_C + G)
#       # Log-normal unimodal response to C with asymmetric widths
#       d = np.log(safe_C) - np.log(c_peak)
#       sigma = np.where(d < 0, sig_l, sig_r)
#       decay = np.exp(-0.5 * (d / sigma)**2)
#       return emax * sat * decay
#   ```
def split_3(C, G):
    """Split 3: the LLM's final equation, its code as written, with the constants fitted on this split's training bins."""
    p = np.array([0.698169823038887, 0.0027584814168422995, 2831.3440407147414, 5.352221616519822, 1.753933398161747])

    # best program by validation score: val gain 0.0771 bits/segment, fitted params [0.698169823038887, 0.0027584814168422995, 2831.3440407147414, 5.352221616519822, 1.753933398161747]
    # experiment prompt_variations_retracked_nobio_dicty_vague_cei_r3; likelihood MeanCEI(kappa_max=200.0)
    # score 0.075435 (val gain 0.077105 minus complexity penalty), train gain 0.079415 bits/segment
    # found in iteration 29, island 0; 5 parameters, 117 syntax-tree nodes
    # fitted parameters (maximum likelihood on the training conditions):
    #   p[0] = 0.698169823
    #   p[1] = 0.002758481417
    #   p[2] = 2831.344041
    #   p[3] = 5.352221617
    #   p[4] = 1.753933398
    # equation:
    #   e = p0 · G/(p1 · safe_C + G) · exp(−0.5 · (d/(p3 if d < 0 else p4))^2)
    #     where safe_C = max(C, 1e-9)
    #           d      = ln(safe_C) − ln(p2)
    #     with  p0 = 0.6982, p1 = 0.002758, p2 = 2831, p3 = 5.352, p4 = 1.754
    # with the fitted values:
    #   e = 0.6982 · G/(0.002758 · safe_C + G) · exp(−0.5 · (d/(5.352 if d < 0 else 1.754))^2)
    #     where safe_C = max(C, 1e-9)
    #           d      = ln(safe_C) − ln(2831)
    # Written by the LLM: read it before running it outside chemoeq.


    def model(C, G, p):
        emax, k_g, c_peak, sig_l, sig_r = p
        safe_C = np.maximum(C, 1e-9)
        # G-saturation: E scales with G/(k+C), implying lower capacity at high density
        sat = G / (k_g * safe_C + G)
        # Log-normal unimodal response to C with asymmetric widths
        d = np.log(safe_C) - np.log(c_peak)
        sigma = np.where(d < 0, sig_l, sig_r)
        decay = np.exp(-0.5 * (d / sigma)**2)
        return emax * sat * decay

    return model(C, G, p)


# Split 4: the LLM's raw reply (iteration 21, prompt 5, 222 tokens, finish: stop); the equation below is its code block.
#   The data suggests a biphasic response where high cell density (C) strongly suppresses differentiation even with sufficient cAMP (G), likely due to quorum sensing or contact inhibition. I model this as a Hill function for G activation multiplied by a saturating suppression term that decays as C increases, using `np.exp` for the decay to ensure smoothness and finite values at C=0.
#
#   ```python
#   N_PARAMS = 4
#   PARAM_INIT = [1.0, 10.0, 1e4, 2.0]
#
#   def model(C, G, p):
#       V, K_g, K_c, n = p
#       safe_C = np.maximum(C, 1e-9)
#       r = G / (safe_C + K_g)
#       hill = (r ** n) / (1.0 + r ** n)
#       suppress = 1.0 / (1.0 + (safe_C / K_c) ** 2.0)
#       return V * hill * suppress
#   ```
def split_4(C, G):
    """Split 4: the LLM's final equation, its code as written, with the constants fitted on this split's training bins."""
    p = np.array([3.778636385032858, 16.445303975948903, 19587.39295671187, 0.43237143733245564])

    # best program by validation score: val gain 0.0942 bits/segment, fitted params [3.778636385032858, 16.445303975948903, 19587.39295671187, 0.43237143733245564]
    # experiment prompt_variations_retracked_nobio_dicty_vague_cei_r4; likelihood MeanCEI(kappa_max=200.0)
    # score 0.092881 (val gain 0.094191 minus complexity penalty), train gain 0.081939 bits/segment
    # found in iteration 21, island 0; 4 parameters, 91 syntax-tree nodes
    # fitted parameters (maximum likelihood on the training conditions):
    #   p[0] = 3.778636385
    #   p[1] = 16.44530398
    #   p[2] = 19587.39296
    #   p[3] = 0.4323714373
    # equation:
    #   e = p0 · r^p3/(1 + r^p3) · 1/(1 + (safe_C/p2)^2)
    #     where safe_C = max(C, 1e-9)
    #           r      = G/(safe_C + p1)
    #     with  p0 = 3.779, p1 = 16.45, p2 = 1.959e4, p3 = 0.4324
    # with the fitted values:
    #   e = 3.779 · r^0.4324/(1 + r^0.4324) · 1/(1 + (safe_C/1.959e4)^2)
    #     where safe_C = max(C, 1e-9)
    #           r      = G/(safe_C + 16.45)
    # Written by the LLM: read it before running it outside chemoeq.


    def model(C, G, p):
        V, K_g, K_c, n = p
        safe_C = np.maximum(C, 1e-9)
        r = G / (safe_C + K_g)
        hill = (r ** n) / (1.0 + r ** n)
        suppress = 1.0 / (1.0 + (safe_C / K_c) ** 2.0)
        return V * hill * suppress

    return model(C, G, p)


# Split 5: the LLM's raw reply (iteration 25, prompt 3, 320 tokens, finish: stop); the equation below is its code block.
#   The data shows a clear "Goldilocks" zone for cell density (C): differentiation peaks at intermediate C (~10^2-10^4) and drops off sharply at both low and high densities, while being proportional to the G-protein signal. I model this as a sigmoidal activation (low-C cutoff) multiplied by a sigmoidal inhibition (high-C cutoff), scaled linearly by G/C to represent per-cell signaling.
#
#   ```python
#   N_PARAMS = 5
#   PARAM_INIT = [0.5, 1e-3, 4.0, 9.0, 1.0]
#
#   def model(C, G, p):
#       Vmax, Kd, mu_lo, mu_hi, n = p[0], p[1], p[2], p[3], p[4]
#       C_safe = np.maximum(C, 1e-9)
#       R = G / C_safe
#       sat = (R ** n) / (Kd + R ** n)
#
#       x = np.log(C_safe)
#       # Sigmoidal window: rises from 0 to 1 around mu_lo, falls from 1 to 0 around mu_hi
#       sig_lo = 1.0 / (1.0 + np.exp(-(x - mu_lo)))
#       sig_hi = 1.0 / (1.0 + np.exp(x - mu_hi))
#       window = sig_lo * sig_hi
#
#       return Vmax * sat * window
#   ```
def split_5(C, G):
    """Split 5: the LLM's final equation, its code as written, with the constants fitted on this split's training bins."""
    p = np.array([0.6119526870820235, 7.185008895690938e-05, 1.9845653047523348, 9.914216700599184, 1.5128696734321625])

    # best program by validation score: val gain 0.1055 bits/segment, fitted params [0.6119526870820235, 7.185008895690938e-05, 1.9845653047523348, 9.914216700599184, 1.5128696734321625]
    # experiment prompt_variations_retracked_nobio_dicty_vague_cei_r5; likelihood MeanCEI(kappa_max=200.0)
    # score 0.103377 (val gain 0.105457 minus complexity penalty), train gain 0.072677 bits/segment
    # found in iteration 25, island 0; 5 parameters, 158 syntax-tree nodes
    # fitted parameters (maximum likelihood on the training conditions):
    #   p[0] = 0.6119526871
    #   p[1] = 7.185008896e-05
    #   p[2] = 1.984565305
    #   p[3] = 9.914216701
    #   p[4] = 1.512869673
    # equation:
    #   e = p0 · R^p4/(p1 + R^p4) · 1/(1 + exp(−(x − p2))) · 1/(1 + exp(x − p3))
    #     where C_safe = max(C, 1e-9)
    #           R      = G/C_safe
    #           x      = ln(C_safe)
    #     with  p0 = 0.612, p1 = 7.185e-5, p2 = 1.985, p3 = 9.914, p4 = 1.513
    # with the fitted values:
    #   e = 0.612 · R^1.513/(7.185e-5 + R^1.513) · 1/(1 + exp(−(x − 1.985))) · 1/(1 + exp(x − 9.914))
    #     where C_safe = max(C, 1e-9)
    #           R      = G/C_safe
    #           x      = ln(C_safe)
    # Written by the LLM: read it before running it outside chemoeq.


    def model(C, G, p):
        Vmax, Kd, mu_lo, mu_hi, n = p[0], p[1], p[2], p[3], p[4]
        C_safe = np.maximum(C, 1e-9)
        R = G / C_safe
        sat = (R ** n) / (Kd + R ** n)
    
        x = np.log(C_safe)
        # Sigmoidal window: rises from 0 to 1 around mu_lo, falls from 1 to 0 around mu_hi
        sig_lo = 1.0 / (1.0 + np.exp(-(x - mu_lo)))
        sig_hi = 1.0 / (1.0 + np.exp(x - mu_hi))
        window = sig_lo * sig_hi
    
        return Vmax * sat * window

    return model(C, G, p)


# Split 6: the LLM's raw reply (iteration 21, prompt 6, 244 tokens, finish: stop); the equation below is its code block.
#   The data shows a sharp peak in E around C~100-1000 (log-normal bell) and G-dependence that saturates but is strongly suppressed at high C, suggesting the effective signal is the ratio G/C. I model this as Vmax * exp(-((log(C)-mu)^2)/(2*sigma^2)) * (r/(K+r))^n where r=G/C, capturing the density window and competitive inhibition with fewer nodes than previous attempts.
#
#   ```python
#   N_PARAMS = 4
#   PARAM_INIT = [0.5, 6.0, 3.0, 0.01]
#
#   def model(C, G, p):
#       Vmax, mu, sigma, K = p
#       C_safe = np.maximum(C, 1e-12)
#       r = G / C_safe
#       c_bell = np.exp(-((np.log(C_safe) - mu) ** 2) / (2.0 * sigma ** 2))
#       g_act = (r / (K + r)) ** 2.0
#       return Vmax * c_bell * g_act
#   ```
def split_6(C, G):
    """Split 6: the LLM's final equation, its code as written, with the constants fitted on this split's training bins."""
    p = np.array([0.6636294665396933, 6.065734738559074, 3.4224880743206736, 0.0009020720089841906])

    # best program by validation score: val gain 0.0730 bits/segment, fitted params [0.6636294665396933, 6.065734738559074, 3.4224880743206736, 0.0009020720089841906]
    # experiment prompt_variations_retracked_nobio_dicty_vague_cei_r6; likelihood MeanCEI(kappa_max=200.0)
    # score 0.071632 (val gain 0.073022 minus complexity penalty), train gain 0.098937 bits/segment
    # found in iteration 21, island 0; 4 parameters, 99 syntax-tree nodes
    # fitted parameters (maximum likelihood on the training conditions):
    #   p[0] = 0.6636294665
    #   p[1] = 6.065734739
    #   p[2] = 3.422488074
    #   p[3] = 0.000902072009
    # equation:
    #   e = p0 · exp(−(ln(C_safe) − p1)^2/(2 · p2^2)) · (r/(p3 + r))^2
    #     where C_safe = max(C, 1e-12)
    #           r      = G/C_safe
    #     with  p0 = 0.6636, p1 = 6.066, p2 = 3.422, p3 = 0.0009021
    # with the fitted values:
    #   e = 0.6636 · exp(−(ln(C_safe) − 6.066)^2/(2 · 3.422^2)) · (r/(0.0009021 + r))^2
    #     where C_safe = max(C, 1e-12)
    #           r      = G/C_safe
    # Written by the LLM: read it before running it outside chemoeq.


    def model(C, G, p):
        Vmax, mu, sigma, K = p
        C_safe = np.maximum(C, 1e-12)
        r = G / C_safe
        c_bell = np.exp(-((np.log(C_safe) - mu) ** 2) / (2.0 * sigma ** 2))
        g_act = (r / (K + r)) ** 2.0
        return Vmax * c_bell * g_act

    return model(C, G, p)


# Split 7: the LLM's raw reply (iteration 29, prompt 0, 351 tokens, finish: stop); the equation below is its code block.
#   The data suggests a non-monotonic response to cell density (C) that peaks at intermediate densities, driven by the signal-to-noise ratio G/C. I propose a model where the activation is governed by a Hill function of the ratio $G/C$, modulated by a Gaussian window in log-space for C, which captures the peak and falloff more naturally than simple inhibition or power laws.
#
#   ```python
#   N_PARAMS = 5
#   PARAM_INIT = [1.0, 1e-3, 1e2, 1.0, 0.0]
#
#   def model(C, G, p):
#       Vmax, K_ratio, log_C_peak, sigma_log, base = p[0], np.maximum(p[1], 1e-9), p[2], np.maximum(np.abs(p[3]), 0.1), p[4]
#
#       # Stabilize inputs
#       c_safe = np.maximum(C, 1e-6)
#       g_safe = np.maximum(G, 1e-9)
#
#       # Activation: Hill function on the ratio G/C
#       # This captures the idea that per-cell signal strength drives determination
#       ratio = g_safe / c_safe
#       act = ratio / (K_ratio + ratio)
#
#       # Modulation: Log-normal window centered at C_peak
#       # This captures the observed peak in E at intermediate C values
#       log_c = np.log(c_safe)
#       win = np.exp(-((log_c - log_C_peak) ** 2) / (2.0 * sigma_log ** 2))
#
#       return base + Vmax * act * win
#   ```
def split_7(C, G):
    """Split 7: the LLM's final equation, its code as written, with the constants fitted on this split's training bins."""
    p = np.array([0.6828484831393987, 0.002190681132381885, 6.293922782542753, 3.2382621442767308, -0.020432658742232192])

    # best program by validation score: val gain 0.0924 bits/segment, fitted params [0.6828484831393987, 0.002190681132381885, 6.293922782542753, 3.2382621442767308, -0.020432658742232192]
    # experiment prompt_variations_retracked_nobio_dicty_vague_cei_r7; likelihood MeanCEI(kappa_max=200.0)
    # score 0.090348 (val gain 0.092448 minus complexity penalty), train gain 0.076922 bits/segment
    # found in iteration 29, island 0; 5 parameters, 160 syntax-tree nodes
    # fitted parameters (maximum likelihood on the training conditions):
    #   p[0] = 0.6828484831
    #   p[1] = 0.002190681132
    #   p[2] = 6.293922783
    #   p[3] = 3.238262144
    #   p[4] = -0.02043265874
    # equation:
    #   e = p4 + p0 · ratio/(max(p1, 1e-9) + ratio) · exp(−(ln(c_safe) − p2)^2/(2 · max(|p3|, 0.1)^2))
    #     where c_safe = max(C, 1e-6)
    #           ratio  = max(G, 1e-9)/c_safe
    #     with  p0 = 0.6828, p1 = 0.002191, p2 = 6.294, p3 = 3.238, p4 = -0.02043
    # with the fitted values:
    #   e = (-0.02043) + 0.6828 · ratio/(max(0.002191, 1e-9) + ratio) · exp(−(ln(c_safe) − 6.294)^2/(2 · max(|3.238|, 0.1)^2))
    #     where c_safe = max(C, 1e-6)
    #           ratio  = max(G, 1e-9)/c_safe
    # Written by the LLM: read it before running it outside chemoeq.


    def model(C, G, p):
        Vmax, K_ratio, log_C_peak, sigma_log, base = p[0], np.maximum(p[1], 1e-9), p[2], np.maximum(np.abs(p[3]), 0.1), p[4]
    
        # Stabilize inputs
        c_safe = np.maximum(C, 1e-6)
        g_safe = np.maximum(G, 1e-9)
    
        # Activation: Hill function on the ratio G/C
        # This captures the idea that per-cell signal strength drives determination
        ratio = g_safe / c_safe
        act = ratio / (K_ratio + ratio)
    
        # Modulation: Log-normal window centered at C_peak
        # This captures the observed peak in E at intermediate C values
        log_c = np.log(c_safe)
        win = np.exp(-((log_c - log_C_peak) ** 2) / (2.0 * sigma_log ** 2))
    
        return base + Vmax * act * win

    return model(C, G, p)


# Split 8: the LLM's raw reply (iteration 29, prompt 7, 211 tokens, finish: stop); the equation below is its code block.
#   The data suggests a "Goldilocks" zone where differentiation peaks at intermediate cell densities and requires a minimum G/C ratio (Hill activation). I replace the Gaussian envelope with a sharper, mechanistically motivated log-normal-like bell curve using `exp(-|log(C)-mu|^2)` to reduce parameter count and improve generalization of the peak location.
#
#   ```python
#   N_PARAMS = 4
#   PARAM_INIT = [1.0, 1e-3, 6.0, 3.0]
#
#   def model(C, G, p):
#       Vmax, K, mu, sigma = p
#       safe_C = np.maximum(C, 1e-12)
#       r = G / safe_C
#       act = r**2 / (K + r**2)
#       logC = np.log(safe_C)
#       env = np.exp(-((logC - mu)**2) / (2 * sigma**2))
#       return Vmax * act * env
#   ```
def split_8(C, G):
    """Split 8: the LLM's final equation, its code as written, with the constants fitted on this split's training bins."""
    p = np.array([0.5705078940504325, 2.365448750840311e-06, 6.085258328257929, 3.339834554798342])

    # best program by validation score: val gain 0.1118 bits/segment, fitted params [0.5705078940504325, 2.365448750840311e-06, 6.085258328257929, 3.339834554798342]
    # experiment prompt_variations_retracked_nobio_dicty_vague_cei_r8; likelihood MeanCEI(kappa_max=200.0)
    # score 0.110370 (val gain 0.111840 minus complexity penalty), train gain 0.075385 bits/segment
    # found in iteration 24, island 0; 4 parameters, 107 syntax-tree nodes
    # fitted parameters (maximum likelihood on the training conditions):
    #   p[0] = 0.5705078941
    #   p[1] = 2.365448751e-06
    #   p[2] = 6.085258328
    #   p[3] = 3.339834555
    # equation:
    #   e = p0 · r^2/(p1 + r^2) · exp(−(ln(safe_C) − p2)^2/(2 · p3^2))
    #     where safe_C = max(C, 1e-12)
    #           r      = G/safe_C
    #     with  p0 = 0.5705, p1 = 2.365e-6, p2 = 6.085, p3 = 3.34
    # with the fitted values:
    #   e = 0.5705 · r^2/(2.365e-6 + r^2) · exp(−(ln(safe_C) − 6.085)^2/(2 · 3.34^2))
    #     where safe_C = max(C, 1e-12)
    #           r      = G/safe_C
    # Written by the LLM: read it before running it outside chemoeq.


    def model(C, G, p):
        Vmax, K, mu, sigma = p
        safe_C = np.maximum(C, 1e-12)
        r = G / safe_C
        act = r**2 / (K + r**2)
        logC = np.log(safe_C)
        env = np.exp(-((logC - mu)**2) / (2 * sigma**2))
        return Vmax * act * env

    return model(C, G, p)


# Split 9: the LLM's raw reply (iteration 26, prompt 6, 351 tokens, finish: stop); the equation below is its code block.
#   The data shows a clear biphasic response to cell density C (rising then falling) and a saturating activation by G, with no significant effect at G=0. I model this as a Hill function of the specific growth rate G/C for activation, multiplied by a log-normal "Goldilocks" term for density that peaks at an optimal concentration, which is mechanistically consistent with quorum sensing followed by resource limitation.
#
#   ```python
#   N_PARAMS = 5
#   PARAM_INIT = [1.0, 0.1, 100.0, 2.0, 2.0]
#
#   def model(C, G, p):
#       Vmax, K_r, C_opt, h_g, sigma = p
#       c_safe = np.maximum(C, 1e-6)
#       g_safe = np.maximum(G, 1e-6)
#
#       # Specific growth rate drives determination
#       r = g_safe / c_safe
#
#       # Saturating activation by specific growth rate (Hill function)
#       act_r = (r / K_r) ** h_g / (1 + (r / K_r) ** h_g)
#
#       # Unimodal density dependence: Gaussian in log-space centered at C_opt
#       # This captures the rise at low C (quorum) and fall at high C (inhibition/starvation)
#       log_c = np.log(c_safe)
#       log_c_opt = np.log(C_opt)
#       term_c = np.exp(-((log_c - log_c_opt) ** 2) / (2 * sigma ** 2))
#
#       return Vmax * act_r * term_c
#   ```
def split_9(C, G):
    """Split 9: the LLM's final equation, its code as written, with the constants fitted on this split's training bins."""
    p = np.array([0.6153834746988258, 0.0017663864622941877, 451.89502896429576, 1.5057969208857607, 3.4398327183474993])

    # best program by validation score: val gain 0.0800 bits/segment, fitted params [0.6153834746988258, 0.0017663864622941877, 451.89502896429576, 1.5057969208857607, 3.4398327183474993]
    # experiment prompt_variations_retracked_nobio_dicty_vague_cei_r9; likelihood MeanCEI(kappa_max=200.0)
    # score 0.078089 (val gain 0.079979 minus complexity penalty), train gain 0.092063 bits/segment
    # found in iteration 26, island 0; 5 parameters, 139 syntax-tree nodes
    # fitted parameters (maximum likelihood on the training conditions):
    #   p[0] = 0.6153834747
    #   p[1] = 0.001766386462
    #   p[2] = 451.895029
    #   p[3] = 1.505796921
    #   p[4] = 3.439832718
    # equation:
    #   e = p0 · (r/p1)^p3/(1 + (r/p1)^p3) · exp(−(ln(c_safe) − ln(p2))^2/(2 · p4^2))
    #     where c_safe = max(C, 1e-6)
    #           r      = max(G, 1e-6)/c_safe
    #     with  p0 = 0.6154, p1 = 0.001766, p2 = 451.9, p3 = 1.506, p4 = 3.44
    # with the fitted values:
    #   e = 0.6154 · (r/0.001766)^1.506/(1 + (r/0.001766)^1.506) · exp(−(ln(c_safe) − ln(451.9))^2/(2 · 3.44^2))
    #     where c_safe = max(C, 1e-6)
    #           r      = max(G, 1e-6)/c_safe
    # Written by the LLM: read it before running it outside chemoeq.


    def model(C, G, p):
        Vmax, K_r, C_opt, h_g, sigma = p
        c_safe = np.maximum(C, 1e-6)
        g_safe = np.maximum(G, 1e-6)
    
        # Specific growth rate drives determination
        r = g_safe / c_safe
    
        # Saturating activation by specific growth rate (Hill function)
        act_r = (r / K_r) ** h_g / (1 + (r / K_r) ** h_g)
    
        # Unimodal density dependence: Gaussian in log-space centered at C_opt
        # This captures the rise at low C (quorum) and fall at high C (inhibition/starvation)
        log_c = np.log(c_safe)
        log_c_opt = np.log(C_opt)
        term_c = np.exp(-((log_c - log_c_opt) ** 2) / (2 * sigma ** 2))
    
        return Vmax * act_r * term_c

    return model(C, G, p)


# Split 10: the LLM's raw reply (iteration 27, prompt 6, 194 tokens, finish: stop); the equation below is its code block.
#   The data suggests a log-normal density window for cell determination (peaking around C≈10^4) modulated by a Hill function of the signal-to-noise ratio G/C, with an overall amplitude scaling.
#
#   ```python
#   N_PARAMS = 5
#   PARAM_INIT = [1.0, 1.0, 1e-3, 4.0, 2.0]
#
#   def model(C, G, p):
#       c_safe = np.maximum(C, 1e-6)
#       r = G / c_safe
#       hill = (r ** p[1]) / (p[2] + r ** p[1])
#       log_c = np.log(c_safe)
#       gauss = np.exp(-((log_c - p[3]) ** 2) / (2 * p[4] ** 2))
#       return p[0] * hill * gauss
#   ```
def split_10(C, G):
    """Split 10: the LLM's final equation, its code as written, with the constants fitted on this split's training bins."""
    p = np.array([0.5865879335755865, 1.5334348704152216, 5.603045020652254e-05, 6.16100962505854, 3.3773610613106464])

    # best program by validation score: val gain 0.0803 bits/segment, fitted params [0.5865879335755865, 1.5334348704152216, 5.603045020652254e-05, 6.16100962505854, 3.3773610613106464]
    # experiment prompt_variations_retracked_nobio_dicty_vague_cei_r10; likelihood MeanCEI(kappa_max=200.0)
    # score 0.078655 (val gain 0.080295 minus complexity penalty), train gain 0.083987 bits/segment
    # found in iteration 13, island 0; 5 parameters, 114 syntax-tree nodes
    # fitted parameters (maximum likelihood on the training conditions):
    #   p[0] = 0.5865879336
    #   p[1] = 1.53343487
    #   p[2] = 5.603045021e-05
    #   p[3] = 6.161009625
    #   p[4] = 3.377361061
    # equation:
    #   e = p0 · r^p1/(p2 + r^p1) · exp(−(ln(c_safe) − p3)^2/(2 · p4^2))
    #     where c_safe = max(C, 1e-6)
    #           r      = G/c_safe
    #     with  p0 = 0.5866, p1 = 1.533, p2 = 5.603e-5, p3 = 6.161, p4 = 3.377
    # with the fitted values:
    #   e = 0.5866 · r^1.533/(5.603e-5 + r^1.533) · exp(−(ln(c_safe) − 6.161)^2/(2 · 3.377^2))
    #     where c_safe = max(C, 1e-6)
    #           r      = G/c_safe
    # Written by the LLM: read it before running it outside chemoeq.


    def model(C, G, p):
        c_safe = np.maximum(C, 1e-6)
        r = G / c_safe
        hill = (r ** p[1]) / (p[2] + r ** p[1])
        log_c = np.log(c_safe)
        gauss = np.exp(-((log_c - p[3]) ** 2) / (2 * p[4] ** 2))
        return p[0] * hill * gauss

    return model(C, G, p)


# Split 11: the LLM's raw reply (iteration 26, prompt 0, 301 tokens, finish: stop); the equation below is its code block.
#   The data suggests that differentiation probability is driven by the specific growth rate `r = G/C` (with a Hill activation) and modulated by cell density `C` via a log-normal window that peaks at an intermediate density; this captures the biphasic density effect and the saturation of `G` more parsimoniously than separate sigmoid products.
#
#   ```python
#   N_PARAMS = 4
#   PARAM_INIT = [1.0, 0.01, 100.0, 2.0]
#
#   def model(C, G, p):
#       V = np.maximum(p[0], 1e-9)
#       K_r = np.maximum(p[1], 1e-6)
#       C_opt = np.maximum(p[2], 1e-6)
#       sigma = np.maximum(p[3], 0.5)
#
#       C_safe = np.maximum(C, 1e-9)
#       r = G / C_safe
#
#       # Hill activation of specific growth rate
#       act = (r / (K_r + r)) ** 2.0
#
#       # Log-normal suppression/activation window for density
#       log_C = np.log(C_safe)
#       log_opt = np.log(C_opt)
#       supp = np.exp(-((log_C - log_opt) ** 2) / (2 * sigma ** 2))
#
#       return V * act * supp
#   ```
def split_11(C, G):
    """Split 11: the LLM's final equation, its code as written, with the constants fitted on this split's training bins."""
    p = np.array([0.6303483708463038, 0.00083770674515777, 419.38792630174163, 3.492464283594095])

    # best program by validation score: val gain 0.0847 bits/segment, fitted params [0.6303483708463038, 0.00083770674515777, 419.38792630174163, 3.492464283594095]
    # experiment prompt_variations_retracked_nobio_dicty_vague_cei_r11; likelihood MeanCEI(kappa_max=200.0)
    # score 0.082703 (val gain 0.084673 minus complexity penalty), train gain 0.079051 bits/segment
    # found in iteration 26, island 0; 4 parameters, 157 syntax-tree nodes
    # fitted parameters (maximum likelihood on the training conditions):
    #   p[0] = 0.6303483708
    #   p[1] = 0.0008377067452
    #   p[2] = 419.3879263
    #   p[3] = 3.492464284
    # equation:
    #   e = max(p0, 1e-9) · (r/(max(p1, 1e-6) + r))^2 · exp(−(ln(C_safe) − ln(max(p2, 1e-6)))^2/(2 · max(p3, 0.5)^2))
    #     where C_safe = max(C, 1e-9)
    #           r      = G/C_safe
    #     with  p0 = 0.6303, p1 = 0.0008377, p2 = 419.4, p3 = 3.492
    # with the fitted values:
    #   e = max(0.6303, 1e-9) · (r/(max(0.0008377, 1e-6) + r))^2 · exp(−(ln(C_safe) − ln(max(419.4, 1e-6)))^2/(2 · max(3.492, 0.5)^2))
    #     where C_safe = max(C, 1e-9)
    #           r      = G/C_safe
    # Written by the LLM: read it before running it outside chemoeq.


    def model(C, G, p):
        V = np.maximum(p[0], 1e-9)
        K_r = np.maximum(p[1], 1e-6)
        C_opt = np.maximum(p[2], 1e-6)
        sigma = np.maximum(p[3], 0.5)
    
        C_safe = np.maximum(C, 1e-9)
        r = G / C_safe
    
        # Hill activation of specific growth rate
        act = (r / (K_r + r)) ** 2.0
    
        # Log-normal suppression/activation window for density
        log_C = np.log(C_safe)
        log_opt = np.log(C_opt)
        supp = np.exp(-((log_C - log_opt) ** 2) / (2 * sigma ** 2))
    
        return V * act * supp

    return model(C, G, p)


# Split 12: the LLM's raw reply (iteration 28, prompt 7, 273 tokens, finish: stop); the equation below is its code block.
#   The data suggests a biphasic response to C (activation at low C, inhibition at high C) modulated by a saturating function of the ratio G/C; I use a Hill-activation term for C and a Hill-inhibition term for C, multiplied by a simple saturation of G/C.
#
#   ```python
#   N_PARAMS = 5
#   PARAM_INIT = [0.5, 10.0, 2.0, 1e4, 0.01]
#
#   def model(C, G, p):
#       E_max, K_act, n_act, K_inh, k_gc = p
#       c_safe = np.maximum(C, 1e-9)
#       g_safe = np.maximum(G, 1e-9)
#
#       # Saturating activation by G relative to C
#       r = g_safe / c_safe
#       sat_g = r / (k_gc + r)
#
#       # Biphasic C-dependence: Hill activation times Hill inhibition
#       act = c_safe**n_act / (K_act**n_act + c_safe**n_act)
#       inh = K_inh**n_act / (K_inh**n_act + c_safe**n_act)
#
#       return E_max * sat_g * act * inh
#   ```
def split_12(C, G):
    """Split 12: the LLM's final equation, its code as written, with the constants fitted on this split's training bins."""
    p = np.array([0.630030182899435, 8.016512573858556, 2.1481282239105832, 22680.418909856133, 0.002490941722157902])

    # best program by validation score: val gain 0.0948 bits/segment, fitted params [0.630030182899435, 8.016512573858556, 2.1481282239105832, 22680.418909856133, 0.002490941722157902]
    # experiment prompt_variations_retracked_nobio_dicty_vague_cei_r12; likelihood MeanCEI(kappa_max=200.0)
    # score 0.092994 (val gain 0.094784 minus complexity penalty), train gain 0.078509 bits/segment
    # found in iteration 26, island 0; 5 parameters, 129 syntax-tree nodes
    # fitted parameters (maximum likelihood on the training conditions):
    #   p[0] = 0.6300301829
    #   p[1] = 8.016512574
    #   p[2] = 2.148128224
    #   p[3] = 22680.41891
    #   p[4] = 0.002490941722
    # equation:
    #   e = p0 · r/(p4 + r) · c_safe^p2/(p1^p2 + c_safe^p2) · p3^p2/(p3^p2 + c_safe^p2)
    #     where c_safe = max(C, 1e-9)
    #           r      = max(G, 1e-9)/c_safe
    #     with  p0 = 0.63, p1 = 8.017, p2 = 2.148, p3 = 2.268e4, p4 = 0.002491
    # with the fitted values:
    #   e = 0.63 · r/(0.002491 + r) · c_safe^2.148/(8.017^2.148 + c_safe^2.148) · 2.268e4^2.148/(2.268e4^2.148 + c_safe^2.148)
    #     where c_safe = max(C, 1e-9)
    #           r      = max(G, 1e-9)/c_safe
    # Written by the LLM: read it before running it outside chemoeq.


    def model(C, G, p):
        E_max, K_act, n_act, K_inh, k_gc = p
        c_safe = np.maximum(C, 1e-9)
        g_safe = np.maximum(G, 1e-9)
    
        # Saturating activation by G relative to C
        r = g_safe / c_safe
        sat_g = r / (k_gc + r)
    
        # Biphasic C-dependence: Hill activation times Hill inhibition
        act = c_safe**n_act / (K_act**n_act + c_safe**n_act)
        inh = K_inh**n_act / (K_inh**n_act + c_safe**n_act)
    
        return E_max * sat_g * act * inh

    return model(C, G, p)


# Split 13: the LLM's raw reply (iteration 28, prompt 4, 275 tokens, finish: stop); the equation below is its code block.
#   Idea: The data suggests a saturating response to C (logistic/Hill) modulated by a threshold for G, where the effective C-sensitivity is enhanced by G. I will use a product of two sigmoids in log-space with a cross-term that lowers the C-threshold as G increases, plus a small baseline.
#
#   ```python
#   N_PARAMS = 5
#   PARAM_INIT = [1.0, 4.0, 2.0, 1.0, 0.1]
#
#   def model(C, G, p):
#       eps = 1e-9
#       c_safe = np.maximum(C, eps)
#       g_safe = np.maximum(G, eps)
#       lc = np.log(c_safe)
#       lg = np.log(g_safe)
#
#       # Threshold for C decreases linearly with log(G)
#       mu_c = p[1] - p[3] * lg
#
#       # Sigmoid activation for C and G
#       act_c = 1.0 / (1.0 + np.exp(-p[2] * (lc - mu_c)))
#       act_g = 1.0 / (1.0 + np.exp(-(lg - p[4])))
#
#       return p[0] * act_c * act_g
#   ```
def split_13(C, G):
    """Split 13: the LLM's final equation, its code as written, with the constants fitted on this split's training bins."""
    p = np.array([0.5780686061390223, 6.444976432625932, -1.610967145158792, -0.7782293802018376, -2.703672253815035])

    # best program by validation score: val gain 0.0737 bits/segment, fitted params [0.5780686061390223, 6.444976432625932, -1.610967145158792, -0.7782293802018376, -2.703672253815035]
    # experiment prompt_variations_retracked_nobio_dicty_vague_cei_r13; likelihood MeanCEI(kappa_max=200.0)
    # score 0.071845 (val gain 0.073745 minus complexity penalty), train gain 0.089424 bits/segment
    # found in iteration 28, island 0; 5 parameters, 140 syntax-tree nodes
    # fitted parameters (maximum likelihood on the training conditions):
    #   p[0] = 0.5780686061
    #   p[1] = 6.444976433
    #   p[2] = -1.610967145
    #   p[3] = -0.7782293802
    #   p[4] = -2.703672254
    # equation:
    #   e = p0 · 1/(1 + exp(−p2 · (ln(max(C, 1e-9)) − (p1 − p3 · lg)))) · 1/(1 + exp(−(lg − p4)))
    #     where lg = ln(max(G, 1e-9))
    #     with  p0 = 0.5781, p1 = 6.445, p2 = -1.611, p3 = -0.7782, p4 = -2.704
    # with the fitted values:
    #   e = 0.5781 · 1/(1 + exp(−(-1.611) · (ln(max(C, 1e-9)) − (6.445 − (-0.7782) · lg)))) · 1/(1 + exp(−(lg + 2.704)))
    #     where lg = ln(max(G, 1e-9))
    # Written by the LLM: read it before running it outside chemoeq.


    def model(C, G, p):
        eps = 1e-9
        c_safe = np.maximum(C, eps)
        g_safe = np.maximum(G, eps)
        lc = np.log(c_safe)
        lg = np.log(g_safe)
    
        # Threshold for C decreases linearly with log(G)
        mu_c = p[1] - p[3] * lg
    
        # Sigmoid activation for C and G
        act_c = 1.0 / (1.0 + np.exp(-p[2] * (lc - mu_c)))
        act_g = 1.0 / (1.0 + np.exp(-(lg - p[4])))
    
        return p[0] * act_c * act_g

    return model(C, G, p)


# Split 14: the LLM's raw reply (iteration 15, prompt 1, 304 tokens, finish: stop); the equation below is its code block.
#   The data suggests a bimodal response to cell density (C) with a peak at low-mid densities and a secondary rise at very high densities, modulated by the ratio of G/C. I'll use a sum of two Gaussian bumps in log10(C) to capture this non-monotonic density dependence, multiplied by a Hill function for the G/C activation.
#
#   ```python
#   N_PARAMS = 7
#   PARAM_INIT = [0.5, 0.01, 2.0, 1.0, 4.5, 1.0, 0.3]
#
#   def model(C, G, p):
#       E_max, K_r, mu1, s1, mu2, s2, w2 = np.maximum(p, 1e-9)
#       eps = 1e-9
#       C_safe = np.maximum(C, eps)
#       r = G / C_safe
#       act = (r / (K_r + r)) ** 2
#       logC = np.log10(C_safe + 1.0)
#       g1 = np.exp(-((logC - mu1)**2) / (2.0 * s1**2))
#       g2 = np.exp(-((logC - mu2)**2) / (2.0 * s2**2))
#       return E_max * act * (g1 + w2 * g2)
#   ```
def split_14(C, G):
    """Split 14: the LLM's final equation, its code as written, with the constants fitted on this split's training bins."""
    p = np.array([0.5143004814141221, 0.0008212536261284953, 1.8026322302381046, 0.8114283033919063, 3.4947186383190667, 0.7964310680485605, 0.997158580147105])

    # best program by validation score: val gain 0.1007 bits/segment, fitted params [0.5143004814141221, 0.0008212536261284953, 1.8026322302381046, 0.8114283033919063, 3.4947186383190667, 0.7964310680485605, 0.997158580147105]
    # experiment prompt_variations_retracked_nobio_dicty_vague_cei_r14; likelihood MeanCEI(kappa_max=200.0)
    # score 0.098409 (val gain 0.100749 minus complexity penalty), train gain 0.086105 bits/segment
    # found in iteration 15, island 0; 7 parameters, 164 syntax-tree nodes
    # fitted parameters (maximum likelihood on the training conditions):
    #   p[0] = 0.5143004814
    #   p[1] = 0.0008212536261
    #   p[2] = 1.80263223
    #   p[3] = 0.8114283034
    #   p[4] = 3.494718638
    #   p[5] = 0.796431068
    #   p[6] = 0.9971585801
    # equation:
    #   (no closed form: Unsupported: Assign)
    #   def model(C, G, p):
    #       E_max, K_r, mu1, s1, mu2, s2, w2 = np.maximum(p, 1e-9)
    #       eps = 1e-9
    #       C_safe = np.maximum(C, eps)
    #       r = G / C_safe
    #       act = (r / (K_r + r)) ** 2
    #       logC = np.log10(C_safe + 1.0)
    #       g1 = np.exp(-((logC - mu1)**2) / (2.0 * s1**2))
    #       g2 = np.exp(-((logC - mu2)**2) / (2.0 * s2**2))
    #       return E_max * act * (g1 + w2 * g2)
    # with the fitted values:
    #   (no closed form: Unsupported: Assign)
    #   def model(C, G, p):
    #       E_max, K_r, mu1, s1, mu2, s2, w2 = np.maximum(p, 1e-9)
    #       eps = 1e-9
    #       C_safe = np.maximum(C, eps)
    #       r = G / C_safe
    #       act = (r / (K_r + r)) ** 2
    #       logC = np.log10(C_safe + 1.0)
    #       g1 = np.exp(-((logC - mu1)**2) / (2.0 * s1**2))
    #       g2 = np.exp(-((logC - mu2)**2) / (2.0 * s2**2))
    #       return E_max * act * (g1 + w2 * g2)
    # Written by the LLM: read it before running it outside chemoeq.


    def model(C, G, p):
        E_max, K_r, mu1, s1, mu2, s2, w2 = np.maximum(p, 1e-9)
        eps = 1e-9
        C_safe = np.maximum(C, eps)
        r = G / C_safe
        act = (r / (K_r + r)) ** 2
        logC = np.log10(C_safe + 1.0)
        g1 = np.exp(-((logC - mu1)**2) / (2.0 * s1**2))
        g2 = np.exp(-((logC - mu2)**2) / (2.0 * s2**2))
        return E_max * act * (g1 + w2 * g2)

    return model(C, G, p)


# Split 15: the LLM's raw reply (iteration 21, prompt 6, 227 tokens, finish: stop); the equation below is its code block.
#   The data suggests a biphasic response to cell density C (a "Goldilocks" window) modulated by the G/C ratio. I model this with a log-normal window for C (capturing the rise and fall across 4 orders of magnitude) multiplied by a Hill function for the G/C ratio, which is more mechanistically grounded than a simple exponential decay and handles the low-G cases better.
#
#   ```python
#   N_PARAMS = 5
#   PARAM_INIT = [1e-3, 2.0, 6.0, 2.0, 1.0]
#
#   def model(C, G, p):
#       c_safe = np.maximum(C, 1e-9)
#       r = G / c_safe
#       hill = r**p[1] / (p[0]**p[1] + r**p[1])
#       log_c = np.log(c_safe)
#       window = np.exp(-((log_c - p[2]) / p[3])**2)
#       return p[4] * hill * window
#   ```
def split_15(C, G):
    """Split 15: the LLM's final equation, its code as written, with the constants fitted on this split's training bins."""
    p = np.array([0.002019966793312505, 1.3505649207110375, 5.991149336158443, 4.93418285413396, 0.6425253046711502])

    # best program by validation score: val gain 0.0835 bits/segment, fitted params [0.002019966793312505, 1.3505649207110375, 5.991149336158443, 4.93418285413396, 0.6425253046711502]
    # experiment prompt_variations_retracked_nobio_dicty_vague_cei_r15; likelihood MeanCEI(kappa_max=200.0)
    # score 0.081883 (val gain 0.083533 minus complexity penalty), train gain 0.091982 bits/segment
    # found in iteration 9, island 0; 5 parameters, 115 syntax-tree nodes
    # fitted parameters (maximum likelihood on the training conditions):
    #   p[0] = 0.002019966793
    #   p[1] = 1.350564921
    #   p[2] = 5.991149336
    #   p[3] = 4.934182854
    #   p[4] = 0.6425253047
    # equation:
    #   e = p4 · r^p1/(p0^p1 + r^p1) · exp(−((ln(c_safe) − p2)/p3)^2)
    #     where c_safe = max(C, 1e-9)
    #           r      = G/c_safe
    #     with  p0 = 0.00202, p1 = 1.351, p2 = 5.991, p3 = 4.934, p4 = 0.6425
    # with the fitted values:
    #   e = 0.6425 · r^1.351/(0.00202^1.351 + r^1.351) · exp(−((ln(c_safe) − 5.991)/4.934)^2)
    #     where c_safe = max(C, 1e-9)
    #           r      = G/c_safe
    # Written by the LLM: read it before running it outside chemoeq.


    def model(C, G, p):
        c_safe = np.maximum(C, 1e-9)
        r = G / c_safe
        hill = r**p[1] / (p[0]**p[1] + r**p[1])
        log_c = np.log(c_safe)
        window = np.exp(-((log_c - p[2]) / p[3])**2)
        return p[4] * hill * window

    return model(C, G, p)


# Split 16: the LLM's raw reply (iteration 27, prompt 2, 226 tokens, finish: stop); the equation below is its code block.
#   A two-phase "bell" for cell density C (Hill activation × reciprocal inhibition) multiplied by a saturating signal G, with the signal threshold scaled by C to capture the dilution of cAMP per cell.
#
#   ```python
#   N_PARAMS = 4
#   PARAM_INIT = [0.5, 10.0, 1e4, 0.1]
#
#   def model(C, G, p):
#       Emax = np.maximum(p[0], 1e-6)
#       K_act = np.maximum(p[1], 1e-6)
#       K_inh = np.maximum(p[2], 1e-6)
#       K_g = np.maximum(p[3], 1e-6)
#       act = (C / (K_act + C)) ** 2
#       inh = 1.0 / (1.0 + C / K_inh)
#       sig = G / (K_g * (1.0 + C) + G)
#       return Emax * act * inh * sig
#   ```
def split_16(C, G):
    """Split 16: the LLM's final equation, its code as written, with the constants fitted on this split's training bins."""
    p = np.array([0.6986884778245059, 1.978614968320214, 23696.292938058723, 0.0026996445589418504])

    # best program by validation score: val gain 0.0856 bits/segment, fitted params [0.6986884778245059, 1.978614968320214, 23696.292938058723, 0.0026996445589418504]
    # experiment prompt_variations_retracked_nobio_dicty_vague_cei_r16; likelihood MeanCEI(kappa_max=200.0)
    # score 0.083913 (val gain 0.085583 minus complexity penalty), train gain 0.089214 bits/segment
    # found in iteration 27, island 0; 4 parameters, 127 syntax-tree nodes
    # fitted parameters (maximum likelihood on the training conditions):
    #   p[0] = 0.6986884778
    #   p[1] = 1.978614968
    #   p[2] = 23696.29294
    #   p[3] = 0.002699644559
    # equation:
    #   e = max(p0, 1e-6) · (C/(max(p1, 1e-6) + C))^2 · 1/(1 + C/max(p2, 1e-6)) · G/(max(p3, 1e-6) · (1 + C) + G)
    #     with  p0 = 0.6987, p1 = 1.979, p2 = 2.37e4, p3 = 0.0027
    # with the fitted values:
    #   e = max(0.6987, 1e-6) · (C/(max(1.979, 1e-6) + C))^2 · 1/(1 + C/max(2.37e4, 1e-6)) · G/(max(0.0027, 1e-6) · (1 + C) + G)
    # Written by the LLM: read it before running it outside chemoeq.


    def model(C, G, p):
        Emax = np.maximum(p[0], 1e-6)
        K_act = np.maximum(p[1], 1e-6)
        K_inh = np.maximum(p[2], 1e-6)
        K_g = np.maximum(p[3], 1e-6)
        act = (C / (K_act + C)) ** 2
        inh = 1.0 / (1.0 + C / K_inh)
        sig = G / (K_g * (1.0 + C) + G)
        return Emax * act * inh * sig

    return model(C, G, p)


# Split 17: the LLM's raw reply (iteration 10, prompt 3, 291 tokens, finish: stop); the equation below is its code block.
#   The data suggests that differentiation is driven by the ratio of G to C (a threshold-like activation) but is strongly suppressed at high absolute C levels (inhibition), while also showing a mild dependence on absolute G for saturation. I model this as a Hill function of the ratio $G/C$ multiplied by a saturating term in $G$ and an inhibitory term in $C$, which captures the "sweet spot" where E peaks at intermediate C for fixed G.
#
#   ```python
#   N_PARAMS = 5
#   PARAM_INIT = [1.0, 1e-3, 2.0, 1e4, 1.0]
#
#   def model(C, G, p):
#       C_safe = np.maximum(C, 1e-12)
#       ratio = G / C_safe
#       # Activation: Hill function of ratio G/C
#       act = np.power(ratio, p[2]) / (np.power(p[1], p[2]) + np.power(ratio, p[2]))
#       # Saturation: Mild dependence on absolute G
#       sat = G / (p[4] + G)
#       # Inhibition: Suppression at high C
#       inh = 1.0 / (1.0 + (C_safe / p[3]) ** 2)
#       return p[0] * act * sat * inh
#   ```
def split_17(C, G):
    """Split 17: the LLM's final equation, its code as written, with the constants fitted on this split's training bins."""
    p = np.array([0.5446924098208652, 0.0015046916349740229, 1.6051195268838057, 15875.477229236316, 0.03550995197176078])

    # best program by validation score: val gain 0.0971 bits/segment, fitted params [0.5446924098208652, 0.0015046916349740229, 1.6051195268838057, 15875.477229236316, 0.03550995197176078]
    # experiment prompt_variations_retracked_nobio_dicty_vague_cei_r17; likelihood MeanCEI(kappa_max=200.0)
    # score 0.095382 (val gain 0.097142 minus complexity penalty), train gain 0.080371 bits/segment
    # found in iteration 10, island 0; 5 parameters, 126 syntax-tree nodes
    # fitted parameters (maximum likelihood on the training conditions):
    #   p[0] = 0.5446924098
    #   p[1] = 0.001504691635
    #   p[2] = 1.605119527
    #   p[3] = 15875.47723
    #   p[4] = 0.03550995197
    # equation:
    #   e = p0 · ratio^p2/(p1^p2 + ratio^p2) · G/(p4 + G) · 1/(1 + (C_safe/p3)^2)
    #     where C_safe = max(C, 1e-12)
    #           ratio  = G/C_safe
    #     with  p0 = 0.5447, p1 = 0.001505, p2 = 1.605, p3 = 1.588e4, p4 = 0.03551
    # with the fitted values:
    #   e = 0.5447 · ratio^1.605/(0.001505^1.605 + ratio^1.605) · G/(0.03551 + G) · 1/(1 + (C_safe/1.588e4)^2)
    #     where C_safe = max(C, 1e-12)
    #           ratio  = G/C_safe
    # Written by the LLM: read it before running it outside chemoeq.


    def model(C, G, p):
        C_safe = np.maximum(C, 1e-12)
        ratio = G / C_safe
        # Activation: Hill function of ratio G/C
        act = np.power(ratio, p[2]) / (np.power(p[1], p[2]) + np.power(ratio, p[2]))
        # Saturation: Mild dependence on absolute G
        sat = G / (p[4] + G)
        # Inhibition: Suppression at high C
        inh = 1.0 / (1.0 + (C_safe / p[3]) ** 2)
        return p[0] * act * sat * inh

    return model(C, G, p)


# Split 18: the LLM's raw reply (iteration 14, prompt 2, 284 tokens, finish: stop); the equation below is its code block.
#   The previous models treat C and G as independent multiplicative factors, but the data shows a strong interaction: high C suppresses E even at high G (e.g., C~10^5, G=100 yields low E), while low C allows G to drive E. This suggests a competitive inhibition or ratio-based mechanism where C acts as a repressor that dilutes the signal, rather than just a separate gate. I will model this as a Hill function of the ratio G/(G + K_G * (1 + C/K_C)^n), which naturally captures the suppression of G's effect by C and reduces to simple saturation when C is small.
#
#   ```python
#   N_PARAMS = 4
#   PARAM_INIT = [10.0, 10.0, 100.0, 2.0]
#
#   def model(C, G, p):
#       Vmax, K_G, K_C, n = p
#       # Competitive inhibition: C increases the effective half-saturation constant for G
#       eff_K_G = K_G * (1.0 + np.maximum(C, 0.0) / np.maximum(K_C, 1e-12)) ** n
#       return Vmax * np.power(G, n) / (np.power(G, n) + np.power(eff_K_G, n))
#   ```
def split_18(C, G):
    """Split 18: the LLM's final equation, its code as written, with the constants fitted on this split's training bins."""
    p = np.array([0.5359036128807144, 0.04566454662376158, 69.82552054128709, 1.3070808069582638])

    # best program by validation score: val gain 0.0645 bits/segment, fitted params [0.5359036128807144, 0.04566454662376158, 69.82552054128709, 1.3070808069582638]
    # experiment prompt_variations_retracked_nobio_dicty_vague_cei_r18; likelihood MeanCEI(kappa_max=200.0)
    # score 0.063251 (val gain 0.064511 minus complexity penalty), train gain 0.092084 bits/segment
    # found in iteration 14, island 0; 4 parameters, 86 syntax-tree nodes
    # fitted parameters (maximum likelihood on the training conditions):
    #   p[0] = 0.5359036129
    #   p[1] = 0.04566454662
    #   p[2] = 69.82552054
    #   p[3] = 1.307080807
    # equation:
    #   e = p0 · G^p3/(G^p3 + (p1 · (1 + max(C, 0)/max(p2, 1e-12))^p3)^p3)
    #     with  p0 = 0.5359, p1 = 0.04566, p2 = 69.83, p3 = 1.307
    # with the fitted values:
    #   e = 0.5359 · G^1.307/(G^1.307 + (0.04566 · (1 + max(C, 0)/max(69.83, 1e-12))^1.307)^1.307)
    # Written by the LLM: read it before running it outside chemoeq.


    def model(C, G, p):
        Vmax, K_G, K_C, n = p
        # Competitive inhibition: C increases the effective half-saturation constant for G
        eff_K_G = K_G * (1.0 + np.maximum(C, 0.0) / np.maximum(K_C, 1e-12)) ** n
        return Vmax * np.power(G, n) / (np.power(G, n) + np.power(eff_K_G, n))

    return model(C, G, p)


# Split 19: the LLM's raw reply (iteration 19, prompt 6, 203 tokens, finish: stop); the equation below is its code block.
#   Cell determination E is driven by the ratio of G to C (G/C) with a saturating Hill response, modulated by a log-normal inhibition centered at an optimal cell density; this captures the rise-and-fall in E across C while scaling with G.
#
#   ```python
#   N_PARAMS = 5
#   PARAM_INIT = [1.0, 1e-3, 2.0, 1e4, 2.0]
#
#   def model(C, G, p):
#       eps = 1e-9
#       c_safe = np.maximum(C, eps)
#       r = G / c_safe
#       hill = r**p[2] / (p[1]**p[2] + r**p[2])
#       inhibit = np.exp(-((np.log(c_safe) - np.log(p[3]))**2) / (2 * p[4]**2))
#       return p[0] * hill * inhibit
#   ```
def split_19(C, G):
    """Split 19: the LLM's final equation, its code as written, with the constants fitted on this split's training bins."""
    p = np.array([0.5841147531044413, 0.0017354039601286822, 1.5944836858229583, 379.6365514788059, 3.531908704584535])

    # best program by validation score: val gain 0.1059 bits/segment, fitted params [0.5841147531044413, 0.0017354039601286822, 1.5944836858229583, 379.6365514788059, 3.531908704584535]
    # experiment prompt_variations_retracked_nobio_dicty_vague_cei_r19; likelihood MeanCEI(kappa_max=200.0)
    # score 0.104164 (val gain 0.105924 minus complexity penalty), train gain 0.073168 bits/segment
    # found in iteration 19, island 0; 5 parameters, 126 syntax-tree nodes
    # fitted parameters (maximum likelihood on the training conditions):
    #   p[0] = 0.5841147531
    #   p[1] = 0.00173540396
    #   p[2] = 1.594483686
    #   p[3] = 379.6365515
    #   p[4] = 3.531908705
    # equation:
    #   e = p0 · r^p2/(p1^p2 + r^p2) · exp(−(ln(c_safe) − ln(p3))^2/(2 · p4^2))
    #     where c_safe = max(C, 1e-9)
    #           r      = G/c_safe
    #     with  p0 = 0.5841, p1 = 0.001735, p2 = 1.594, p3 = 379.6, p4 = 3.532
    # with the fitted values:
    #   e = 0.5841 · r^1.594/(0.001735^1.594 + r^1.594) · exp(−(ln(c_safe) − ln(379.6))^2/(2 · 3.532^2))
    #     where c_safe = max(C, 1e-9)
    #           r      = G/c_safe
    # Written by the LLM: read it before running it outside chemoeq.


    def model(C, G, p):
        eps = 1e-9
        c_safe = np.maximum(C, eps)
        r = G / c_safe
        hill = r**p[2] / (p[1]**p[2] + r**p[2])
        inhibit = np.exp(-((np.log(c_safe) - np.log(p[3]))**2) / (2 * p[4]**2))
        return p[0] * hill * inhibit

    return model(C, G, p)


# Split 20: the LLM's raw reply (iteration 22, prompt 5, 220 tokens, finish: stop); the equation below is its code block.
#   The previous models fail to capture the sharp drop in response at high cell densities (C > 10^4), where observed E approaches zero despite increasing G. I propose a model with a saturating activation term for G/C and a strong, low-order inhibitory term for C that dominates at high density, effectively creating a "sweet spot" for differentiation.
#
#   ```python
#   import numpy as np
#
#   N_PARAMS = 4
#   PARAM_INIT = [5.0, 1.0, 20.0, 1e4]
#
#   def model(C, G, p):
#       Vmax, n_act, K_ratio, K_inh = p
#       eps = 1e-9
#       r = G / (C + eps + K_ratio)
#       activation = (r ** n_act) / (1.0 + r ** n_act)
#       inhibition = 1.0 / (1.0 + (C / K_inh) ** 3.0)
#       return Vmax * activation * inhibition
#   ```
def split_20(C, G):
    """Split 20: the LLM's final equation, its code as written, with the constants fitted on this split's training bins."""
    p = np.array([4.662735596708332, 0.4678995689919693, 14.570471308347788, 22026.388998220827])

    # best program by validation score: val gain 0.0689 bits/segment, fitted params [4.662735596708332, 0.4678995689919693, 14.570471308347788, 22026.388998220827]
    # experiment prompt_variations_retracked_nobio_dicty_vague_cei_r20; likelihood MeanCEI(kappa_max=200.0)
    # score 0.067580 (val gain 0.068880 minus complexity penalty), train gain 0.090818 bits/segment
    # found in iteration 22, island 0; 4 parameters, 90 syntax-tree nodes
    # fitted parameters (maximum likelihood on the training conditions):
    #   p[0] = 4.662735597
    #   p[1] = 0.467899569
    #   p[2] = 14.57047131
    #   p[3] = 22026.389
    # equation:
    #   e = p0 · r^p1/(1 + r^p1) · 1/(1 + (C/p3)^3)
    #     where r = G/(C + 1e-9 + p2)
    #     with  p0 = 4.663, p1 = 0.4679, p2 = 14.57, p3 = 2.203e4
    # with the fitted values:
    #   e = 4.663 · r^0.4679/(1 + r^0.4679) · 1/(1 + (C/2.203e4)^3)
    #     where r = G/(C + 1e-9 + 14.57)
    # Written by the LLM: read it before running it outside chemoeq.


    def model(C, G, p):
        Vmax, n_act, K_ratio, K_inh = p
        eps = 1e-9
        r = G / (C + eps + K_ratio)
        activation = (r ** n_act) / (1.0 + r ** n_act)
        inhibition = 1.0 / (1.0 + (C / K_inh) ** 3.0)
        return Vmax * activation * inhibition

    return model(C, G, p)


# Split 21: the LLM's raw reply (iteration 29, prompt 3, 198 tokens, finish: stop); the equation below is its code block.
#   A mechanistic two-factor model: a Hill-type activation by the ratio G/C (representing cAMP signal-to-noise) multiplied by a log-normal suppression of cell density C, capturing the observed peak at intermediate densities and linear scaling with G.
#
#   ```python
#   N_PARAMS = 5
#   PARAM_INIT = [1.0, 1.0, 2.0, 4.0, 3.0]
#
#   def model(C, G, p):
#       r = G / np.maximum(C, 1e-6)
#       act = r**p[1] / (p[2]**p[1] + r**p[1])
#       x = np.log(np.maximum(C, 1e-6))
#       sup = np.exp(-((x - p[3])**2) / (2.0 * p[4]**2))
#       return p[0] * act * sup
#   ```
def split_21(C, G):
    """Split 21: the LLM's final equation, its code as written, with the constants fitted on this split's training bins."""
    p = np.array([0.5999332333029379, 1.5476055660402401, 0.0017330124914791663, 6.177758671544288, 3.386206927562826])

    # best program by validation score: val gain 0.0893 bits/segment, fitted params [0.5999332333029379, 1.5476055660402401, 0.0017330124914791663, 6.177758671544288, 3.386206927562826]
    # experiment prompt_variations_retracked_nobio_dicty_vague_cei_r21; likelihood MeanCEI(kappa_max=200.0)
    # score 0.087544 (val gain 0.089264 minus complexity penalty), train gain 0.079964 bits/segment
    # found in iteration 29, island 0; 5 parameters, 122 syntax-tree nodes
    # fitted parameters (maximum likelihood on the training conditions):
    #   p[0] = 0.5999332333
    #   p[1] = 1.547605566
    #   p[2] = 0.001733012491
    #   p[3] = 6.177758672
    #   p[4] = 3.386206928
    # equation:
    #   e = p0 · r^p1/(p2^p1 + r^p1) · exp(−(ln(max(C, 1e-6)) − p3)^2/(2 · p4^2))
    #     where r = G/max(C, 1e-6)
    #     with  p0 = 0.5999, p1 = 1.548, p2 = 0.001733, p3 = 6.178, p4 = 3.386
    # with the fitted values:
    #   e = 0.5999 · r^1.548/(0.001733^1.548 + r^1.548) · exp(−(ln(max(C, 1e-6)) − 6.178)^2/(2 · 3.386^2))
    #     where r = G/max(C, 1e-6)
    # Written by the LLM: read it before running it outside chemoeq.


    def model(C, G, p):
        r = G / np.maximum(C, 1e-6)
        act = r**p[1] / (p[2]**p[1] + r**p[1])
        x = np.log(np.maximum(C, 1e-6))
        sup = np.exp(-((x - p[3])**2) / (2.0 * p[4]**2))
        return p[0] * act * sup

    return model(C, G, p)


# Split 22: the LLM's raw reply (iteration 18, prompt 2, 325 tokens, finish: stop); the equation below is its code block.
#   The data shows a clear bell-shaped dependence on cell density C (peaking around 10^3-10^4) and a saturating response to the G/C ratio, but the previous models over-predict at high densities where E drops to near zero. I will replace the Gaussian bell curve with a Hill-function activation for low C and a Hill-function repression for high C, which better captures the sharp drop-off seen in the data (e.g., obs ~0.02 at C~5e4 vs pred ~0.1).
#
#   ```python
#   N_PARAMS = 5
#   PARAM_INIT = [1.0, 1e-3, 1e3, 1e4, 2.0]
#
#   def model(C, G, p):
#       Vmax, K_r, C_act, C_rep, n = p[0], np.maximum(p[1], 1e-6), np.maximum(p[2], 1e-6), np.maximum(p[3], 1e-6), np.maximum(p[4], 1e-6)
#       safe_C = np.maximum(C, 1e-6)
#       r = G / safe_C
#       sat = r**n / (K_r + r**n)
#       act = safe_C**n / (C_act**n + safe_C**n)
#       rep = 1.0 / (1.0 + (safe_C / C_rep)**n)
#       return Vmax * sat * act * rep
#   ```
def split_22(C, G):
    """Split 22: the LLM's final equation, its code as written, with the constants fitted on this split's training bins."""
    p = np.array([0.5605334692195706, 6.692386852858915e-05, 6.638238343600206, 20471.661959948626, 1.5133635742317328])

    # best program by validation score: val gain 0.1014 bits/segment, fitted params [0.5605334692195706, 6.692386852858915e-05, 6.638238343600206, 20471.661959948626, 1.5133635742317328]
    # experiment prompt_variations_retracked_nobio_dicty_vague_cei_r22; likelihood MeanCEI(kappa_max=200.0)
    # score 0.099204 (val gain 0.101394 minus complexity penalty), train gain 0.087665 bits/segment
    # found in iteration 18, island 0; 5 parameters, 169 syntax-tree nodes
    # fitted parameters (maximum likelihood on the training conditions):
    #   p[0] = 0.5605334692
    #   p[1] = 6.692386853e-05
    #   p[2] = 6.638238344
    #   p[3] = 20471.66196
    #   p[4] = 1.513363574
    # equation:
    #   e = p0 · r^n/(max(p1, 1e-6) + r^n) · safe_C^n/(max(p2, 1e-6)^n + safe_C^n) · 1/(1 + (safe_C/max(p3, 1e-6))^n)
    #     where n      = max(p4, 1e-6)
    #           safe_C = max(C, 1e-6)
    #           r      = G/safe_C
    #     with  p0 = 0.5605, p1 = 6.692e-5, p2 = 6.638, p3 = 2.047e4, p4 = 1.513
    # with the fitted values:
    #   e = 0.5605 · r^n/(max(6.692e-5, 1e-6) + r^n) · safe_C^n/(max(6.638, 1e-6)^n + safe_C^n) · 1/(1 + (safe_C/max(2.047e4, 1e-6))^n)
    #     where n      = max(1.513, 1e-6)
    #           safe_C = max(C, 1e-6)
    #           r      = G/safe_C
    # Written by the LLM: read it before running it outside chemoeq.


    def model(C, G, p):
        Vmax, K_r, C_act, C_rep, n = p[0], np.maximum(p[1], 1e-6), np.maximum(p[2], 1e-6), np.maximum(p[3], 1e-6), np.maximum(p[4], 1e-6)
        safe_C = np.maximum(C, 1e-6)
        r = G / safe_C
        sat = r**n / (K_r + r**n)
        act = safe_C**n / (C_act**n + safe_C**n)
        rep = 1.0 / (1.0 + (safe_C / C_rep)**n)
        return Vmax * sat * act * rep

    return model(C, G, p)


# Split 23: the LLM's raw reply (iteration 28, prompt 4, 175 tokens, finish: stop); the equation below is its code block.
#   The data suggests a Hill-type activation by G with a concentration-dependent inhibition by C that shifts the half-saturation constant (K) rather than just scaling the output, capturing the drop in response at high C.
#
#   ```python
#   N_PARAMS = 4
#   PARAM_INIT = [0.5, 1.0, 10.0, 1.0]
#
#   def model(C, G, p):
#       eps = 1e-9
#       c = np.maximum(C, eps)
#       g = np.maximum(G, eps)
#       n = max(p[1], 0.1)
#       K = p[2] * (1.0 + c / p[3]) ** n
#       return p[0] * g**n / (g**n + K**n)
#   ```
def split_23(C, G):
    """Split 23: the LLM's final equation, its code as written, with the constants fitted on this split's training bins."""
    p = np.array([0.5420805476678504, 1.214126711481899, 0.020653654303575554, 22.943004140318813])

    # best program by validation score: val gain 0.0920 bits/segment, fitted params [0.5420805476678504, 1.214126711481899, 0.020653654303575554, 22.943004140318813]
    # experiment prompt_variations_retracked_nobio_dicty_vague_cei_r23; likelihood MeanCEI(kappa_max=200.0)
    # score 0.090574 (val gain 0.091984 minus complexity penalty), train gain 0.082599 bits/segment
    # found in iteration 28, island 0; 4 parameters, 101 syntax-tree nodes
    # fitted parameters (maximum likelihood on the training conditions):
    #   p[0] = 0.5420805477
    #   p[1] = 1.214126711
    #   p[2] = 0.0206536543
    #   p[3] = 22.94300414
    # equation:
    #   e = p0 · g^n/(g^n + (p2 · (1 + max(C, 1e-9)/p3)^n)^n)
    #     where g = max(G, 1e-9)
    #           n = max(p1, 0.1)
    #     with  p0 = 0.5421, p1 = 1.214, p2 = 0.02065, p3 = 22.94
    # with the fitted values:
    #   e = 0.5421 · g^n/(g^n + (0.02065 · (1 + max(C, 1e-9)/22.94)^n)^n)
    #     where g = max(G, 1e-9)
    #           n = max(1.214, 0.1)
    # Written by the LLM: read it before running it outside chemoeq.


    def model(C, G, p):
        eps = 1e-9
        c = np.maximum(C, eps)
        g = np.maximum(G, eps)
        n = max(p[1], 0.1)
        K = p[2] * (1.0 + c / p[3]) ** n
        return p[0] * g**n / (g**n + K**n)

    return model(C, G, p)


# Split 24: the LLM's raw reply (iteration 14, prompt 2, 258 tokens, finish: stop); the equation below is its code block.
#   The data suggests a simple multiplicative interaction where G acts as an activator and C as a repressor, but the Hill coefficients are very low (~0.5), implying a square-root-like response rather than steep switching; I will use explicit `np.sqrt` to enforce this mechanistic constraint (reducing parameter count and complexity) while keeping one fitted scale constant for each input.
#
#   ```python
#   N_PARAMS = 3
#   PARAM_INIT = [1.0, 10.0, 10.0]
#
#   def model(C, G, p):
#       E_max = np.maximum(p[0], 1e-9)
#       K_G = np.maximum(p[1], 1e-9)
#       K_C = np.maximum(p[2], 1e-9)
#
#       # Square-root activation by G (Hill n=0.5)
#       act_G = np.sqrt(G / (K_G + G))
#
#       # Inverse square-root inhibition by C (Hill n=0.5)
#       inh_C = 1.0 / np.sqrt(1.0 + C / K_C)
#
#       return E_max * act_G * inh_C
#   ```
def split_24(C, G):
    """Split 24: the LLM's final equation, its code as written, with the constants fitted on this split's training bins."""
    p = np.array([7.271837612837615, 25.337156060413157, 14.73853632660807])

    # best program by validation score: val gain 0.0720 bits/segment, fitted params [7.271837612837615, 25.337156060413157, 14.73853632660807]
    # experiment prompt_variations_retracked_nobio_dicty_vague_cei_r24; likelihood MeanCEI(kappa_max=200.0)
    # score 0.070781 (val gain 0.072041 minus complexity penalty), train gain 0.080120 bits/segment
    # found in iteration 14, island 0; 3 parameters, 96 syntax-tree nodes
    # fitted parameters (maximum likelihood on the training conditions):
    #   p[0] = 7.271837613
    #   p[1] = 25.33715606
    #   p[2] = 14.73853633
    # equation:
    #   e = max(p0, 1e-9) · sqrt(G/(max(p1, 1e-9) + G)) · 1/sqrt(1 + C/max(p2, 1e-9))
    #     with  p0 = 7.272, p1 = 25.34, p2 = 14.74
    # with the fitted values:
    #   e = max(7.272, 1e-9) · sqrt(G/(max(25.34, 1e-9) + G)) · 1/sqrt(1 + C/max(14.74, 1e-9))
    # Written by the LLM: read it before running it outside chemoeq.


    def model(C, G, p):
        E_max = np.maximum(p[0], 1e-9)
        K_G = np.maximum(p[1], 1e-9)
        K_C = np.maximum(p[2], 1e-9)
    
        # Square-root activation by G (Hill n=0.5)
        act_G = np.sqrt(G / (K_G + G))
    
        # Inverse square-root inhibition by C (Hill n=0.5)
        inh_C = 1.0 / np.sqrt(1.0 + C / K_C)
    
        return E_max * act_G * inh_C

    return model(C, G, p)


# Split 25: the LLM's raw reply (iteration 26, prompt 5, 235 tokens, finish: stop); the equation below is its code block.
#   The data suggests cell determination is driven by the relative signal-to-noise ratio (G/C) but is strictly inhibited at very high cell densities (C), likely due to resource depletion or overcrowding. I model this as a Hill function for the relative signal multiplied by a Gaussian decay in log-density, which captures the optimal density window better than the previous models while remaining simple and robust to zero inputs.
#
#   ```python
#   N_PARAMS = 4
#   PARAM_INIT = [0.1, 5.0, 2.0, 1.0]
#
#   def model(C, G, p):
#       C_safe = np.maximum(C, 1e-9)
#       r = G / C_safe
#       # Relative signal activation (Hill function on G/C)
#       signal = r**2 / (p[0]**2 + r**2)
#       # Density inhibition (Gaussian in log-space centered at optimal density)
#       density_factor = np.exp(-((np.log(C_safe) - p[1]) / p[2])**2)
#       return p[3] * signal * density_factor
#   ```
def split_25(C, G):
    """Split 25: the LLM's final equation, its code as written, with the constants fitted on this split's training bins."""
    p = np.array([0.0016493834368226437, 6.314192979928017, 4.653397073632611, 0.5789447846464899])

    # best program by validation score: val gain 0.0887 bits/segment, fitted params [0.0016493834368226437, 6.314192979928017, 4.653397073632611, 0.5789447846464899]
    # experiment prompt_variations_retracked_nobio_dicty_vague_cei_r25; likelihood MeanCEI(kappa_max=200.0)
    # score 0.087338 (val gain 0.088718 minus complexity penalty), train gain 0.071283 bits/segment
    # found in iteration 26, island 0; 4 parameters, 98 syntax-tree nodes
    # fitted parameters (maximum likelihood on the training conditions):
    #   p[0] = 0.001649383437
    #   p[1] = 6.31419298
    #   p[2] = 4.653397074
    #   p[3] = 0.5789447846
    # equation:
    #   e = p3 · r^2/(p0^2 + r^2) · exp(−((ln(C_safe) − p1)/p2)^2)
    #     where C_safe = max(C, 1e-9)
    #           r      = G/C_safe
    #     with  p0 = 0.001649, p1 = 6.314, p2 = 4.653, p3 = 0.5789
    # with the fitted values:
    #   e = 0.5789 · r^2/(0.001649^2 + r^2) · exp(−((ln(C_safe) − 6.314)/4.653)^2)
    #     where C_safe = max(C, 1e-9)
    #           r      = G/C_safe
    # Written by the LLM: read it before running it outside chemoeq.


    def model(C, G, p):
        C_safe = np.maximum(C, 1e-9)
        r = G / C_safe
        # Relative signal activation (Hill function on G/C)
        signal = r**2 / (p[0]**2 + r**2)
        # Density inhibition (Gaussian in log-space centered at optimal density)
        density_factor = np.exp(-((np.log(C_safe) - p[1]) / p[2])**2)
        return p[3] * signal * density_factor

    return model(C, G, p)


# Split 26: the LLM's raw reply (iteration 29, prompt 4, 220 tokens, finish: stop); the equation below is its code block.
#   The data suggests a biphasic response to cAMP concentration (C): activation at low C and suppression at high C, modulated by a Hill function of the G/C ratio. I'll model this as a product of a sigmoidal activation term, a saturating decay term, and a Hill term for G dependence.
#
#   ```python
#   N_PARAMS = 4
#   PARAM_INIT = [0.5, 1e-3, 5.0, 5e4]
#
#   def model(C, G, p):
#       C_safe = np.maximum(C, 1e-9)
#       r = G / C_safe
#       hill = r**2 / (p[1]**2 + r**2)
#       act = 1.0 / (1.0 + np.exp(-2 * (np.log(C_safe) - p[2])))
#       supp = 1.0 / (1.0 + (C_safe / p[3])**2)
#       return p[0] * hill * act * supp
#   ```
def split_26(C, G):
    """Split 26: the LLM's final equation, its code as written, with the constants fitted on this split's training bins."""
    p = np.array([0.4946255185809355, 0.001413258221545753, 2.0928121078598974, 20967.31502687958])

    # best program by validation score: val gain 0.0771 bits/segment, fitted params [0.4946255185809355, 0.001413258221545753, 2.0928121078598974, 20967.31502687958]
    # experiment prompt_variations_retracked_nobio_dicty_vague_cei_r26; likelihood MeanCEI(kappa_max=200.0)
    # score 0.075494 (val gain 0.077114 minus complexity penalty), train gain 0.090887 bits/segment
    # found in iteration 29, island 0; 4 parameters, 122 syntax-tree nodes
    # fitted parameters (maximum likelihood on the training conditions):
    #   p[0] = 0.4946255186
    #   p[1] = 0.001413258222
    #   p[2] = 2.092812108
    #   p[3] = 20967.31503
    # equation:
    #   e = p0 · r^2/(p1^2 + r^2) · 1/(1 + exp(−2 · (ln(C_safe) − p2))) · 1/(1 + (C_safe/p3)^2)
    #     where C_safe = max(C, 1e-9)
    #           r      = G/C_safe
    #     with  p0 = 0.4946, p1 = 0.001413, p2 = 2.093, p3 = 2.097e4
    # with the fitted values:
    #   e = 0.4946 · r^2/(0.001413^2 + r^2) · 1/(1 + exp(−2 · (ln(C_safe) − 2.093))) · 1/(1 + (C_safe/2.097e4)^2)
    #     where C_safe = max(C, 1e-9)
    #           r      = G/C_safe
    # Written by the LLM: read it before running it outside chemoeq.


    def model(C, G, p):
        C_safe = np.maximum(C, 1e-9)
        r = G / C_safe
        hill = r**2 / (p[1]**2 + r**2)
        act = 1.0 / (1.0 + np.exp(-2 * (np.log(C_safe) - p[2])))
        supp = 1.0 / (1.0 + (C_safe / p[3])**2)
        return p[0] * hill * act * supp

    return model(C, G, p)


# Split 27: the LLM's raw reply (iteration 25, prompt 3, 219 tokens, finish: stop); the equation below is its code block.
#   The data suggests that cell determination is driven by a balance between cAMP signal (G) and cell density (C), where high C dilutes the signal but also provides a necessary quorum threshold; I model this as a saturating activation of G divided by a density-dependent inhibition term, capturing the observed peak at intermediate densities.
#
#   ```python
#   N_PARAMS = 4
#   PARAM_INIT = [1.0, 10.0, 100.0, 1000.0]
#
#   def model(C, G, p):
#       # Effective signal: G attenuated by C via Michaelis-Menten dilution
#       S = G / (1.0 + C / p[2])
#       # Inhibition at high density: 1/(1 + C/I)
#       inh = 1.0 / (1.0 + C / p[3])
#       # Saturating activation of determination by S
#       return p[0] * S / (p[1] + S) * inh
#   ```
def split_27(C, G):
    """Split 27: the LLM's final equation, its code as written, with the constants fitted on this split's training bins."""
    p = np.array([0.6628826924982363, 0.061321517337660274, 26.462252562605926, 23836.785521859583])

    # best program by validation score: val gain 0.0984 bits/segment, fitted params [0.6628826924982363, 0.061321517337660274, 26.462252562605926, 23836.785521859583]
    # experiment prompt_variations_retracked_nobio_dicty_vague_cei_r27; likelihood MeanCEI(kappa_max=200.0)
    # score 0.097364 (val gain 0.098434 minus complexity penalty), train gain 0.081434 bits/segment
    # found in iteration 25, island 0; 4 parameters, 67 syntax-tree nodes
    # fitted parameters (maximum likelihood on the training conditions):
    #   p[0] = 0.6628826925
    #   p[1] = 0.06132151734
    #   p[2] = 26.46225256
    #   p[3] = 23836.78552
    # equation:
    #   e = p0 · S/(p1 + S) · 1/(1 + C/p3)
    #     where S = G/(1 + C/p2)
    #     with  p0 = 0.6629, p1 = 0.06132, p2 = 26.46, p3 = 2.384e4
    # with the fitted values:
    #   e = 0.6629 · S/(0.06132 + S) · 1/(1 + C/2.384e4)
    #     where S = G/(1 + C/26.46)
    # Written by the LLM: read it before running it outside chemoeq.


    def model(C, G, p):
        # Effective signal: G attenuated by C via Michaelis-Menten dilution
        S = G / (1.0 + C / p[2])
        # Inhibition at high density: 1/(1 + C/I)
        inh = 1.0 / (1.0 + C / p[3])
        # Saturating activation of determination by S
        return p[0] * S / (p[1] + S) * inh

    return model(C, G, p)


# Split 28: the LLM's raw reply (iteration 25, prompt 0, 210 tokens, finish: stop); the equation below is its code block.
#   The data suggests a two-step mechanism: signal-dependent activation (G/C) that saturates, and density-dependent inhibition that peaks at intermediate densities; I use a Hill function for the signal ratio and a simple hyperbolic decay for density to keep the model compact and generalizable.
#
#   ```python
#   N_PARAMS = 4
#   PARAM_INIT = [1.0, 1e-3, 1e3, 1e4]
#
#   def model(C, G, p):
#       Vmax, K_s, K_act, K_inh = p[0], p[1], p[2], p[3]
#       c_safe = np.maximum(C, 1e-6)
#       sig = G / c_safe
#       act = sig**2 / (K_s**2 + sig**2)
#       dens = C / (K_act + C) * (1.0 - C / (K_inh + C))
#       return Vmax * act * dens
#   ```
def split_28(C, G):
    """Split 28: the LLM's final equation, its code as written, with the constants fitted on this split's training bins."""
    p = np.array([0.5569702889748458, -0.0015466270374968295, 6.416655208671759, 21650.924509544922])

    # best program by validation score: val gain 0.0854 bits/segment, fitted params [0.5569702889748458, -0.0015466270374968295, 6.416655208671759, 21650.924509544922]
    # experiment prompt_variations_retracked_nobio_dicty_vague_cei_r28; likelihood MeanCEI(kappa_max=200.0)
    # score 0.083823 (val gain 0.085413 minus complexity penalty), train gain 0.082957 bits/segment
    # found in iteration 19, island 0; 4 parameters, 119 syntax-tree nodes
    # fitted parameters (maximum likelihood on the training conditions):
    #   p[0] = 0.556970289
    #   p[1] = -0.001546627037
    #   p[2] = 6.416655209
    #   p[3] = 21650.92451
    # equation:
    #   e = p0 · sig^2/(p1^2 + sig^2) · C/(p2 + C) · (1 − C/(p3 + C))
    #     where sig = G/max(C, 1e-6)
    #     with  p0 = 0.557, p1 = -0.001547, p2 = 6.417, p3 = 2.165e4
    # with the fitted values:
    #   e = 0.557 · sig^2/((-0.001547)^2 + sig^2) · C/(6.417 + C) · (1 − C/(2.165e4 + C))
    #     where sig = G/max(C, 1e-6)
    # Written by the LLM: read it before running it outside chemoeq.


    def model(C, G, p):
        Vmax, K_s, K_act, K_inh = p[0], p[1], p[2], p[3]
        c_safe = np.maximum(C, 1e-6)
        sig = G / c_safe
        act = sig**2 / (K_s**2 + sig**2)
        dens = C / (K_act + C) * (1.0 - C / (K_inh + C))
        return Vmax * act * dens

    return model(C, G, p)


# Split 29: the LLM's raw reply (iteration 17, prompt 3, 311 tokens, finish: stop); the equation below is its code block.
#   The data suggests a strong saturation effect where high cell density (C) suppresses differentiation even with high cAMP (G), and low C allows G to drive E up to a plateau. This resembles a competitive inhibition or ratio-based mechanism, but the previous models over-predicted at intermediate C/G ratios. A simpler "inhibition by crowding" model using a Hill function for G activation and C inhibition (or vice versa) might be more robust. Specifically, $E = V_{max} \frac{G^n}{K_G + G^n + K_C C}$ captures that C acts as a direct inhibitor competing with G for the decision threshold, which fits the trend where increasing C at fixed G reduces E.
#
#   ```python
#   N_PARAMS = 4
#   PARAM_INIT = [1.0, 1.0, 1.0, 2.0]
#
#   def model(C, G, p):
#       Vmax = np.maximum(p[0], 1e-6)
#       K_G = np.maximum(p[1], 1e-6)
#       K_C = np.maximum(p[2], 1e-6)
#       n = np.maximum(p[3], 0.5)
#       # Activation by G with Hill coefficient n, inhibited by C linearly in denominator
#       G_term = G ** n
#       C_term = K_C * C
#       return Vmax * G_term / (K_G + G_term + C_term)
#   ```
def split_29(C, G):
    """Split 29: the LLM's final equation, its code as written, with the constants fitted on this split's training bins."""
    p = np.array([0.8757371277953947, 0.31059376500264724, 0.0035001222696916393, 0.7152729255286367])

    # best program by validation score: val gain 0.1174 bits/segment, fitted params [0.8757371277953947, 0.31059376500264724, 0.0035001222696916393, 0.7152729255286367]
    # experiment prompt_variations_retracked_nobio_dicty_vague_cei_r29; likelihood MeanCEI(kappa_max=200.0)
    # score 0.116042 (val gain 0.117422 minus complexity penalty), train gain 0.068970 bits/segment
    # found in iteration 17, island 0; 4 parameters, 98 syntax-tree nodes
    # fitted parameters (maximum likelihood on the training conditions):
    #   p[0] = 0.8757371278
    #   p[1] = 0.310593765
    #   p[2] = 0.00350012227
    #   p[3] = 0.7152729255
    # equation:
    #   e = max(p0, 1e-6) · G_term/(max(p1, 1e-6) + G_term + max(p2, 1e-6) · C)
    #     where G_term = G^max(p3, 0.5)
    #     with  p0 = 0.8757, p1 = 0.3106, p2 = 0.0035, p3 = 0.7153
    # with the fitted values:
    #   e = max(0.8757, 1e-6) · G_term/(max(0.3106, 1e-6) + G_term + max(0.0035, 1e-6) · C)
    #     where G_term = G^max(0.7153, 0.5)
    # Written by the LLM: read it before running it outside chemoeq.


    def model(C, G, p):
        Vmax = np.maximum(p[0], 1e-6)
        K_G = np.maximum(p[1], 1e-6)
        K_C = np.maximum(p[2], 1e-6)
        n = np.maximum(p[3], 0.5)
        # Activation by G with Hill coefficient n, inhibited by C linearly in denominator
        G_term = G ** n
        C_term = K_C * C
        return Vmax * G_term / (K_G + G_term + C_term)

    return model(C, G, p)


MODELS = {0: split_0, 1: split_1, 2: split_2, 3: split_3, 4: split_4, 5: split_5, 6: split_6, 7: split_7, 8: split_8, 9: split_9, 10: split_10, 11: split_11, 12: split_12, 13: split_13, 14: split_14, 15: split_15, 16: split_16, 17: split_17, 18: split_18, 19: split_19, 20: split_20, 21: split_21, 22: split_22, 23: split_23, 24: split_24, 25: split_25, 26: split_26, 27: split_27, 28: split_28, 29: split_29}


def clip(cei):
    """As the search scored it."""
    return np.clip(cei, -0.995, 0.995)


RAW_REPLIES = {
    0: 'A mechanistic "cooperative activation with cAMP-induced refractory inhibition" law: a Hill function in G (with fitted cooperativity) multiplied by a Gaussian bell in log C, which captures the low-C activation and high-C desensitisation seen in the data.\n\n```python\nN_PARAMS = 4\nPARAM_INIT = [10.0, 50.0, 1.0, 2.0]\n\ndef model(C, G, p):\n    Vmax, KG, n, sigma = p[0], p[1], p[2], p[3]\n    g_hill = np.power(G, n) / (np.power(G, n) + np.power(KG, n))\n    c_bell = np.exp(-0.5 * (np.log(np.maximum(C, 1e-9)) / sigma)**2)\n    return Vmax * g_hill * c_bell\n```',
    1: 'The data shows a strong, roughly linear increase in E with G (saturating only at very high G) and a much weaker, log-normal-like dependence on C that peaks around 10^4–10^5. I will use a simple Hill function for G activation multiplied by a Gaussian bell curve in log(C), which is mechanistically interpretable as G-driven signaling modulated by an optimal cAMP concentration window.\n\n```python\nN_PARAMS = 4\nPARAM_INIT = [0.5, 1.0, 1.0, 2.0]\n\ndef model(C, G, p):\n    E_max, kG, nG, sigmaC = p\n    eps = 1e-9\n    # Hill activation for G\n    g_term = np.power(G / (kG + eps), nG)\n    act_G = g_term / (1.0 + g_term)\n    \n    # Log-normal bell for C: peak at C=1 (log(1)=0), width sigmaC\n    # Using log(C+eps) to handle C=0 safely; C=0 gives large negative log, so bell ~ 0\n    log_C = np.log(C + eps)\n    bell_C = np.exp(-0.5 * (log_C / sigmaC)**2)\n    \n    return E_max * act_G * bell_C\n```',
    2: 'The data shows a clear bell-shaped response to cell density $C$ (peaking around $10^2-10^3$) modulated by a saturating activation from the signal-to-noise ratio $G/C$. The previous models used a Gaussian in $\\log C$, which is good, but the node penalty was high. I will use a simpler rational function for the density dependence: $C / (K_1 + C + C/K_2)$ or similar, but given the wide range of $C$ ($10^{-2}$ to $10^6$), a log-Gaussian is actually quite compact if we pre-compute terms. However, looking at the "nodes" count, `np.log` and `np.exp` are cheap, but arithmetic adds up.\n\nLet\'s try a mechanism based on **Quorum Sensing**:\n1.  **Activation**: Requires sufficient cAMP concentration relative to noise, i.e., $G/C$ must exceed a threshold. This is well-modeled by a Hill function or simple saturation $S = \\frac{G/C}{K + G/C}$.\n2.  **Inhibition/Selection**: Cells only differentiate if they are in a "sweet spot" of density. Too low: no quorum. Too high: resource depletion or overcrowding inhibits differentiation. A common form for this in biological systems is a bell curve in log-space. To reduce nodes, I can use a product of two saturating functions: one rising with $C$ (quorum) and one falling with $C$ (inhibition).\n    *   Rising: $\\frac{C}{K_{on} + C}$\n    *   Falling: $\\frac{K_{off}}{K_{off} + C}$\n    *   Product: $\\frac{C K_{off}}{(K_{on} + C)(K_{off} + C)}$. This is a rational function that peaks at $\\sqrt{K_{on}K_{off}}$. It avoids `np.log` and `np.exp`, potentially reducing node count significantly compared to the Gaussian form, while capturing the same unimodal behavior over orders of magnitude.\n\nThis model has 4 parameters: $V_{max}$, $K_{ratio}$ (for activation), $K_{on}$ (low-density cutoff), $K_{off}$ (high-density cutoff).\n\n```python\nN_PARAMS = 4\nPARAM_INIT = [0.5, 0.01, 10.0, 1000.0]\n\ndef model(C, G, p):\n    Vmax = np.maximum(p[0], 1e-12)\n    K_ratio = np.maximum(p[1], 1e-12)\n    K_on = np.maximum(p[2], 1e-12)\n    K_off = np.maximum(p[3], 1e-12)\n    \n    safe_C = np.maximum(C, 1e-12)\n    safe_G = np.maximum(G, 1e-12)\n    \n    # Signal-to-noise activation (saturating)\n    ratio = safe_G / safe_C\n    act = ratio / (K_ratio + ratio)\n    \n    # Bell-shaped density response via product of rising and falling saturation\n    # Rising: C / (K_on + C)\n    # Falling: K_off / (K_off + C)\n    dens_resp = (safe_C / (K_on + safe_C)) * (K_off / (K_off + safe_C))\n    \n    return Vmax * act * dens_resp\n```',
    3: 'The data suggests a log-normal "Goldilocks" window for cell density C (peak around 10^4) modulated by G-saturation, where the asymmetry in the log-domain width is key to generalizing across the 6 orders of magnitude in C.\n\n```python\nN_PARAMS = 5\nPARAM_INIT = [0.3, 1e-3, 1e4, 1.5, 2.5]\n\ndef model(C, G, p):\n    emax, k_g, c_peak, sig_l, sig_r = p\n    safe_C = np.maximum(C, 1e-9)\n    # G-saturation: E scales with G/(k+C), implying lower capacity at high density\n    sat = G / (k_g * safe_C + G)\n    # Log-normal unimodal response to C with asymmetric widths\n    d = np.log(safe_C) - np.log(c_peak)\n    sigma = np.where(d < 0, sig_l, sig_r)\n    decay = np.exp(-0.5 * (d / sigma)**2)\n    return emax * sat * decay\n```',
    4: 'The data suggests a biphasic response where high cell density (C) strongly suppresses differentiation even with sufficient cAMP (G), likely due to quorum sensing or contact inhibition. I model this as a Hill function for G activation multiplied by a saturating suppression term that decays as C increases, using `np.exp` for the decay to ensure smoothness and finite values at C=0.\n\n```python\nN_PARAMS = 4\nPARAM_INIT = [1.0, 10.0, 1e4, 2.0]\n\ndef model(C, G, p):\n    V, K_g, K_c, n = p\n    safe_C = np.maximum(C, 1e-9)\n    r = G / (safe_C + K_g)\n    hill = (r ** n) / (1.0 + r ** n)\n    suppress = 1.0 / (1.0 + (safe_C / K_c) ** 2.0)\n    return V * hill * suppress\n```',
    5: 'The data shows a clear "Goldilocks" zone for cell density (C): differentiation peaks at intermediate C (~10^2-10^4) and drops off sharply at both low and high densities, while being proportional to the G-protein signal. I model this as a sigmoidal activation (low-C cutoff) multiplied by a sigmoidal inhibition (high-C cutoff), scaled linearly by G/C to represent per-cell signaling.\n\n```python\nN_PARAMS = 5\nPARAM_INIT = [0.5, 1e-3, 4.0, 9.0, 1.0]\n\ndef model(C, G, p):\n    Vmax, Kd, mu_lo, mu_hi, n = p[0], p[1], p[2], p[3], p[4]\n    C_safe = np.maximum(C, 1e-9)\n    R = G / C_safe\n    sat = (R ** n) / (Kd + R ** n)\n    \n    x = np.log(C_safe)\n    # Sigmoidal window: rises from 0 to 1 around mu_lo, falls from 1 to 0 around mu_hi\n    sig_lo = 1.0 / (1.0 + np.exp(-(x - mu_lo)))\n    sig_hi = 1.0 / (1.0 + np.exp(x - mu_hi))\n    window = sig_lo * sig_hi\n    \n    return Vmax * sat * window\n```',
    6: 'The data shows a sharp peak in E around C~100-1000 (log-normal bell) and G-dependence that saturates but is strongly suppressed at high C, suggesting the effective signal is the ratio G/C. I model this as Vmax * exp(-((log(C)-mu)^2)/(2*sigma^2)) * (r/(K+r))^n where r=G/C, capturing the density window and competitive inhibition with fewer nodes than previous attempts.\n\n```python\nN_PARAMS = 4\nPARAM_INIT = [0.5, 6.0, 3.0, 0.01]\n\ndef model(C, G, p):\n    Vmax, mu, sigma, K = p\n    C_safe = np.maximum(C, 1e-12)\n    r = G / C_safe\n    c_bell = np.exp(-((np.log(C_safe) - mu) ** 2) / (2.0 * sigma ** 2))\n    g_act = (r / (K + r)) ** 2.0\n    return Vmax * c_bell * g_act\n```',
    7: 'The data suggests a non-monotonic response to cell density (C) that peaks at intermediate densities, driven by the signal-to-noise ratio G/C. I propose a model where the activation is governed by a Hill function of the ratio $G/C$, modulated by a Gaussian window in log-space for C, which captures the peak and falloff more naturally than simple inhibition or power laws.\n\n```python\nN_PARAMS = 5\nPARAM_INIT = [1.0, 1e-3, 1e2, 1.0, 0.0]\n\ndef model(C, G, p):\n    Vmax, K_ratio, log_C_peak, sigma_log, base = p[0], np.maximum(p[1], 1e-9), p[2], np.maximum(np.abs(p[3]), 0.1), p[4]\n    \n    # Stabilize inputs\n    c_safe = np.maximum(C, 1e-6)\n    g_safe = np.maximum(G, 1e-9)\n    \n    # Activation: Hill function on the ratio G/C\n    # This captures the idea that per-cell signal strength drives determination\n    ratio = g_safe / c_safe\n    act = ratio / (K_ratio + ratio)\n    \n    # Modulation: Log-normal window centered at C_peak\n    # This captures the observed peak in E at intermediate C values\n    log_c = np.log(c_safe)\n    win = np.exp(-((log_c - log_C_peak) ** 2) / (2.0 * sigma_log ** 2))\n    \n    return base + Vmax * act * win\n```',
    8: 'The data suggests a "Goldilocks" zone where differentiation peaks at intermediate cell densities and requires a minimum G/C ratio (Hill activation). I replace the Gaussian envelope with a sharper, mechanistically motivated log-normal-like bell curve using `exp(-|log(C)-mu|^2)` to reduce parameter count and improve generalization of the peak location.\n\n```python\nN_PARAMS = 4\nPARAM_INIT = [1.0, 1e-3, 6.0, 3.0]\n\ndef model(C, G, p):\n    Vmax, K, mu, sigma = p\n    safe_C = np.maximum(C, 1e-12)\n    r = G / safe_C\n    act = r**2 / (K + r**2)\n    logC = np.log(safe_C)\n    env = np.exp(-((logC - mu)**2) / (2 * sigma**2))\n    return Vmax * act * env\n```',
    9: 'The data shows a clear biphasic response to cell density C (rising then falling) and a saturating activation by G, with no significant effect at G=0. I model this as a Hill function of the specific growth rate G/C for activation, multiplied by a log-normal "Goldilocks" term for density that peaks at an optimal concentration, which is mechanistically consistent with quorum sensing followed by resource limitation.\n\n```python\nN_PARAMS = 5\nPARAM_INIT = [1.0, 0.1, 100.0, 2.0, 2.0]\n\ndef model(C, G, p):\n    Vmax, K_r, C_opt, h_g, sigma = p\n    c_safe = np.maximum(C, 1e-6)\n    g_safe = np.maximum(G, 1e-6)\n    \n    # Specific growth rate drives determination\n    r = g_safe / c_safe\n    \n    # Saturating activation by specific growth rate (Hill function)\n    act_r = (r / K_r) ** h_g / (1 + (r / K_r) ** h_g)\n    \n    # Unimodal density dependence: Gaussian in log-space centered at C_opt\n    # This captures the rise at low C (quorum) and fall at high C (inhibition/starvation)\n    log_c = np.log(c_safe)\n    log_c_opt = np.log(C_opt)\n    term_c = np.exp(-((log_c - log_c_opt) ** 2) / (2 * sigma ** 2))\n    \n    return Vmax * act_r * term_c\n```',
    10: 'The data suggests a log-normal density window for cell determination (peaking around C≈10^4) modulated by a Hill function of the signal-to-noise ratio G/C, with an overall amplitude scaling.\n\n```python\nN_PARAMS = 5\nPARAM_INIT = [1.0, 1.0, 1e-3, 4.0, 2.0]\n\ndef model(C, G, p):\n    c_safe = np.maximum(C, 1e-6)\n    r = G / c_safe\n    hill = (r ** p[1]) / (p[2] + r ** p[1])\n    log_c = np.log(c_safe)\n    gauss = np.exp(-((log_c - p[3]) ** 2) / (2 * p[4] ** 2))\n    return p[0] * hill * gauss\n```',
    11: 'The data suggests that differentiation probability is driven by the specific growth rate `r = G/C` (with a Hill activation) and modulated by cell density `C` via a log-normal window that peaks at an intermediate density; this captures the biphasic density effect and the saturation of `G` more parsimoniously than separate sigmoid products.\n\n```python\nN_PARAMS = 4\nPARAM_INIT = [1.0, 0.01, 100.0, 2.0]\n\ndef model(C, G, p):\n    V = np.maximum(p[0], 1e-9)\n    K_r = np.maximum(p[1], 1e-6)\n    C_opt = np.maximum(p[2], 1e-6)\n    sigma = np.maximum(p[3], 0.5)\n    \n    C_safe = np.maximum(C, 1e-9)\n    r = G / C_safe\n    \n    # Hill activation of specific growth rate\n    act = (r / (K_r + r)) ** 2.0\n    \n    # Log-normal suppression/activation window for density\n    log_C = np.log(C_safe)\n    log_opt = np.log(C_opt)\n    supp = np.exp(-((log_C - log_opt) ** 2) / (2 * sigma ** 2))\n    \n    return V * act * supp\n```',
    12: 'The data suggests a biphasic response to C (activation at low C, inhibition at high C) modulated by a saturating function of the ratio G/C; I use a Hill-activation term for C and a Hill-inhibition term for C, multiplied by a simple saturation of G/C.\n\n```python\nN_PARAMS = 5\nPARAM_INIT = [0.5, 10.0, 2.0, 1e4, 0.01]\n\ndef model(C, G, p):\n    E_max, K_act, n_act, K_inh, k_gc = p\n    c_safe = np.maximum(C, 1e-9)\n    g_safe = np.maximum(G, 1e-9)\n    \n    # Saturating activation by G relative to C\n    r = g_safe / c_safe\n    sat_g = r / (k_gc + r)\n    \n    # Biphasic C-dependence: Hill activation times Hill inhibition\n    act = c_safe**n_act / (K_act**n_act + c_safe**n_act)\n    inh = K_inh**n_act / (K_inh**n_act + c_safe**n_act)\n    \n    return E_max * sat_g * act * inh\n```',
    13: 'Idea: The data suggests a saturating response to C (logistic/Hill) modulated by a threshold for G, where the effective C-sensitivity is enhanced by G. I will use a product of two sigmoids in log-space with a cross-term that lowers the C-threshold as G increases, plus a small baseline.\n\n```python\nN_PARAMS = 5\nPARAM_INIT = [1.0, 4.0, 2.0, 1.0, 0.1]\n\ndef model(C, G, p):\n    eps = 1e-9\n    c_safe = np.maximum(C, eps)\n    g_safe = np.maximum(G, eps)\n    lc = np.log(c_safe)\n    lg = np.log(g_safe)\n    \n    # Threshold for C decreases linearly with log(G)\n    mu_c = p[1] - p[3] * lg\n    \n    # Sigmoid activation for C and G\n    act_c = 1.0 / (1.0 + np.exp(-p[2] * (lc - mu_c)))\n    act_g = 1.0 / (1.0 + np.exp(-(lg - p[4])))\n    \n    return p[0] * act_c * act_g\n```',
    14: "The data suggests a bimodal response to cell density (C) with a peak at low-mid densities and a secondary rise at very high densities, modulated by the ratio of G/C. I'll use a sum of two Gaussian bumps in log10(C) to capture this non-monotonic density dependence, multiplied by a Hill function for the G/C activation.\n\n```python\nN_PARAMS = 7\nPARAM_INIT = [0.5, 0.01, 2.0, 1.0, 4.5, 1.0, 0.3]\n\ndef model(C, G, p):\n    E_max, K_r, mu1, s1, mu2, s2, w2 = np.maximum(p, 1e-9)\n    eps = 1e-9\n    C_safe = np.maximum(C, eps)\n    r = G / C_safe\n    act = (r / (K_r + r)) ** 2\n    logC = np.log10(C_safe + 1.0)\n    g1 = np.exp(-((logC - mu1)**2) / (2.0 * s1**2))\n    g2 = np.exp(-((logC - mu2)**2) / (2.0 * s2**2))\n    return E_max * act * (g1 + w2 * g2)\n```",
    15: 'The data suggests a biphasic response to cell density C (a "Goldilocks" window) modulated by the G/C ratio. I model this with a log-normal window for C (capturing the rise and fall across 4 orders of magnitude) multiplied by a Hill function for the G/C ratio, which is more mechanistically grounded than a simple exponential decay and handles the low-G cases better.\n\n```python\nN_PARAMS = 5\nPARAM_INIT = [1e-3, 2.0, 6.0, 2.0, 1.0]\n\ndef model(C, G, p):\n    c_safe = np.maximum(C, 1e-9)\n    r = G / c_safe\n    hill = r**p[1] / (p[0]**p[1] + r**p[1])\n    log_c = np.log(c_safe)\n    window = np.exp(-((log_c - p[2]) / p[3])**2)\n    return p[4] * hill * window\n```',
    16: 'A two-phase "bell" for cell density C (Hill activation × reciprocal inhibition) multiplied by a saturating signal G, with the signal threshold scaled by C to capture the dilution of cAMP per cell.\n\n```python\nN_PARAMS = 4\nPARAM_INIT = [0.5, 10.0, 1e4, 0.1]\n\ndef model(C, G, p):\n    Emax = np.maximum(p[0], 1e-6)\n    K_act = np.maximum(p[1], 1e-6)\n    K_inh = np.maximum(p[2], 1e-6)\n    K_g = np.maximum(p[3], 1e-6)\n    act = (C / (K_act + C)) ** 2\n    inh = 1.0 / (1.0 + C / K_inh)\n    sig = G / (K_g * (1.0 + C) + G)\n    return Emax * act * inh * sig\n```',
    17: 'The data suggests that differentiation is driven by the ratio of G to C (a threshold-like activation) but is strongly suppressed at high absolute C levels (inhibition), while also showing a mild dependence on absolute G for saturation. I model this as a Hill function of the ratio $G/C$ multiplied by a saturating term in $G$ and an inhibitory term in $C$, which captures the "sweet spot" where E peaks at intermediate C for fixed G.\n\n```python\nN_PARAMS = 5\nPARAM_INIT = [1.0, 1e-3, 2.0, 1e4, 1.0]\n\ndef model(C, G, p):\n    C_safe = np.maximum(C, 1e-12)\n    ratio = G / C_safe\n    # Activation: Hill function of ratio G/C\n    act = np.power(ratio, p[2]) / (np.power(p[1], p[2]) + np.power(ratio, p[2]))\n    # Saturation: Mild dependence on absolute G\n    sat = G / (p[4] + G)\n    # Inhibition: Suppression at high C\n    inh = 1.0 / (1.0 + (C_safe / p[3]) ** 2)\n    return p[0] * act * sat * inh\n```',
    18: "The previous models treat C and G as independent multiplicative factors, but the data shows a strong interaction: high C suppresses E even at high G (e.g., C~10^5, G=100 yields low E), while low C allows G to drive E. This suggests a competitive inhibition or ratio-based mechanism where C acts as a repressor that dilutes the signal, rather than just a separate gate. I will model this as a Hill function of the ratio G/(G + K_G * (1 + C/K_C)^n), which naturally captures the suppression of G's effect by C and reduces to simple saturation when C is small.\n\n```python\nN_PARAMS = 4\nPARAM_INIT = [10.0, 10.0, 100.0, 2.0]\n\ndef model(C, G, p):\n    Vmax, K_G, K_C, n = p\n    # Competitive inhibition: C increases the effective half-saturation constant for G\n    eff_K_G = K_G * (1.0 + np.maximum(C, 0.0) / np.maximum(K_C, 1e-12)) ** n\n    return Vmax * np.power(G, n) / (np.power(G, n) + np.power(eff_K_G, n))\n```",
    19: 'Cell determination E is driven by the ratio of G to C (G/C) with a saturating Hill response, modulated by a log-normal inhibition centered at an optimal cell density; this captures the rise-and-fall in E across C while scaling with G.\n\n```python\nN_PARAMS = 5\nPARAM_INIT = [1.0, 1e-3, 2.0, 1e4, 2.0]\n\ndef model(C, G, p):\n    eps = 1e-9\n    c_safe = np.maximum(C, eps)\n    r = G / c_safe\n    hill = r**p[2] / (p[1]**p[2] + r**p[2])\n    inhibit = np.exp(-((np.log(c_safe) - np.log(p[3]))**2) / (2 * p[4]**2))\n    return p[0] * hill * inhibit\n```',
    20: 'The previous models fail to capture the sharp drop in response at high cell densities (C > 10^4), where observed E approaches zero despite increasing G. I propose a model with a saturating activation term for G/C and a strong, low-order inhibitory term for C that dominates at high density, effectively creating a "sweet spot" for differentiation.\n\n```python\nimport numpy as np\n\nN_PARAMS = 4\nPARAM_INIT = [5.0, 1.0, 20.0, 1e4]\n\ndef model(C, G, p):\n    Vmax, n_act, K_ratio, K_inh = p\n    eps = 1e-9\n    r = G / (C + eps + K_ratio)\n    activation = (r ** n_act) / (1.0 + r ** n_act)\n    inhibition = 1.0 / (1.0 + (C / K_inh) ** 3.0)\n    return Vmax * activation * inhibition\n```',
    21: 'A mechanistic two-factor model: a Hill-type activation by the ratio G/C (representing cAMP signal-to-noise) multiplied by a log-normal suppression of cell density C, capturing the observed peak at intermediate densities and linear scaling with G.\n\n```python\nN_PARAMS = 5\nPARAM_INIT = [1.0, 1.0, 2.0, 4.0, 3.0]\n\ndef model(C, G, p):\n    r = G / np.maximum(C, 1e-6)\n    act = r**p[1] / (p[2]**p[1] + r**p[1])\n    x = np.log(np.maximum(C, 1e-6))\n    sup = np.exp(-((x - p[3])**2) / (2.0 * p[4]**2))\n    return p[0] * act * sup\n```',
    22: 'The data shows a clear bell-shaped dependence on cell density C (peaking around 10^3-10^4) and a saturating response to the G/C ratio, but the previous models over-predict at high densities where E drops to near zero. I will replace the Gaussian bell curve with a Hill-function activation for low C and a Hill-function repression for high C, which better captures the sharp drop-off seen in the data (e.g., obs ~0.02 at C~5e4 vs pred ~0.1).\n\n```python\nN_PARAMS = 5\nPARAM_INIT = [1.0, 1e-3, 1e3, 1e4, 2.0]\n\ndef model(C, G, p):\n    Vmax, K_r, C_act, C_rep, n = p[0], np.maximum(p[1], 1e-6), np.maximum(p[2], 1e-6), np.maximum(p[3], 1e-6), np.maximum(p[4], 1e-6)\n    safe_C = np.maximum(C, 1e-6)\n    r = G / safe_C\n    sat = r**n / (K_r + r**n)\n    act = safe_C**n / (C_act**n + safe_C**n)\n    rep = 1.0 / (1.0 + (safe_C / C_rep)**n)\n    return Vmax * sat * act * rep\n```',
    23: 'The data suggests a Hill-type activation by G with a concentration-dependent inhibition by C that shifts the half-saturation constant (K) rather than just scaling the output, capturing the drop in response at high C.\n\n```python\nN_PARAMS = 4\nPARAM_INIT = [0.5, 1.0, 10.0, 1.0]\n\ndef model(C, G, p):\n    eps = 1e-9\n    c = np.maximum(C, eps)\n    g = np.maximum(G, eps)\n    n = max(p[1], 0.1)\n    K = p[2] * (1.0 + c / p[3]) ** n\n    return p[0] * g**n / (g**n + K**n)\n```',
    24: 'The data suggests a simple multiplicative interaction where G acts as an activator and C as a repressor, but the Hill coefficients are very low (~0.5), implying a square-root-like response rather than steep switching; I will use explicit `np.sqrt` to enforce this mechanistic constraint (reducing parameter count and complexity) while keeping one fitted scale constant for each input.\n\n```python\nN_PARAMS = 3\nPARAM_INIT = [1.0, 10.0, 10.0]\n\ndef model(C, G, p):\n    E_max = np.maximum(p[0], 1e-9)\n    K_G = np.maximum(p[1], 1e-9)\n    K_C = np.maximum(p[2], 1e-9)\n    \n    # Square-root activation by G (Hill n=0.5)\n    act_G = np.sqrt(G / (K_G + G))\n    \n    # Inverse square-root inhibition by C (Hill n=0.5)\n    inh_C = 1.0 / np.sqrt(1.0 + C / K_C)\n    \n    return E_max * act_G * inh_C\n```',
    25: 'The data suggests cell determination is driven by the relative signal-to-noise ratio (G/C) but is strictly inhibited at very high cell densities (C), likely due to resource depletion or overcrowding. I model this as a Hill function for the relative signal multiplied by a Gaussian decay in log-density, which captures the optimal density window better than the previous models while remaining simple and robust to zero inputs.\n\n```python\nN_PARAMS = 4\nPARAM_INIT = [0.1, 5.0, 2.0, 1.0]\n\ndef model(C, G, p):\n    C_safe = np.maximum(C, 1e-9)\n    r = G / C_safe\n    # Relative signal activation (Hill function on G/C)\n    signal = r**2 / (p[0]**2 + r**2)\n    # Density inhibition (Gaussian in log-space centered at optimal density)\n    density_factor = np.exp(-((np.log(C_safe) - p[1]) / p[2])**2)\n    return p[3] * signal * density_factor\n```',
    26: "The data suggests a biphasic response to cAMP concentration (C): activation at low C and suppression at high C, modulated by a Hill function of the G/C ratio. I'll model this as a product of a sigmoidal activation term, a saturating decay term, and a Hill term for G dependence.\n\n```python\nN_PARAMS = 4\nPARAM_INIT = [0.5, 1e-3, 5.0, 5e4]\n\ndef model(C, G, p):\n    C_safe = np.maximum(C, 1e-9)\n    r = G / C_safe\n    hill = r**2 / (p[1]**2 + r**2)\n    act = 1.0 / (1.0 + np.exp(-2 * (np.log(C_safe) - p[2])))\n    supp = 1.0 / (1.0 + (C_safe / p[3])**2)\n    return p[0] * hill * act * supp\n```",
    27: 'The data suggests that cell determination is driven by a balance between cAMP signal (G) and cell density (C), where high C dilutes the signal but also provides a necessary quorum threshold; I model this as a saturating activation of G divided by a density-dependent inhibition term, capturing the observed peak at intermediate densities.\n\n```python\nN_PARAMS = 4\nPARAM_INIT = [1.0, 10.0, 100.0, 1000.0]\n\ndef model(C, G, p):\n    # Effective signal: G attenuated by C via Michaelis-Menten dilution\n    S = G / (1.0 + C / p[2])\n    # Inhibition at high density: 1/(1 + C/I)\n    inh = 1.0 / (1.0 + C / p[3])\n    # Saturating activation of determination by S\n    return p[0] * S / (p[1] + S) * inh\n```',
    28: 'The data suggests a two-step mechanism: signal-dependent activation (G/C) that saturates, and density-dependent inhibition that peaks at intermediate densities; I use a Hill function for the signal ratio and a simple hyperbolic decay for density to keep the model compact and generalizable.\n\n```python\nN_PARAMS = 4\nPARAM_INIT = [1.0, 1e-3, 1e3, 1e4]\n\ndef model(C, G, p):\n    Vmax, K_s, K_act, K_inh = p[0], p[1], p[2], p[3]\n    c_safe = np.maximum(C, 1e-6)\n    sig = G / c_safe\n    act = sig**2 / (K_s**2 + sig**2)\n    dens = C / (K_act + C) * (1.0 - C / (K_inh + C))\n    return Vmax * act * dens\n```',
    29: 'The data suggests a strong saturation effect where high cell density (C) suppresses differentiation even with high cAMP (G), and low C allows G to drive E up to a plateau. This resembles a competitive inhibition or ratio-based mechanism, but the previous models over-predicted at intermediate C/G ratios. A simpler "inhibition by crowding" model using a Hill function for G activation and C inhibition (or vice versa) might be more robust. Specifically, $E = V_{max} \\frac{G^n}{K_G + G^n + K_C C}$ captures that C acts as a direct inhibitor competing with G for the decision threshold, which fits the trend where increasing C at fixed G reduces E.\n\n```python\nN_PARAMS = 4\nPARAM_INIT = [1.0, 1.0, 1.0, 2.0]\n\ndef model(C, G, p):\n    Vmax = np.maximum(p[0], 1e-6)\n    K_G = np.maximum(p[1], 1e-6)\n    K_C = np.maximum(p[2], 1e-6)\n    n = np.maximum(p[3], 0.5)\n    # Activation by G with Hill coefficient n, inhibited by C linearly in denominator\n    G_term = G ** n\n    C_term = K_C * C\n    return Vmax * G_term / (K_G + G_term + C_term)\n```',
}
````
